# Ghosts in the machine: Shifting distributions of temperature and stomatal aperture manifest as artifactual behavior in leaf gas exchange variables

**DOI:** 10.64898/2026.12.09.772581

**Authors:** Fulton E. Rockwell

## Abstract

The response of derived gas-exchange quantities to VPD, ABA, drought, and CO_2_ are routinely reported absent any accounting for distributional effects, despite evidence that environmental forcings drive changes in stomatal distributions.

A model of areole scale leaf gas exchange for both hypostomatous and amphistomatous leaves is employed to explore the behavior of errors in quantities derived from gas exchange (GX), reported as functions of the normalized root means square error (NRMSE) of the distributions.

Empirical rules relating behavior in *A*/*c*_*i*_ space to unique physiological states are not supported. NRMSE is shown to be a good predictor of the direction and general magnitude of errors and can be estimated from a stomatal conductance frequency histogram. Negative CO_2_ gradients are reproduced as distributional artifacts further amplified by temperature variations arising from the distribution of latent heat loss.

Leaf gas exchange analysis depends on an assumption that the dispersion of stomatal apertures remains constant even as the mean responds to environmental forcing. New approaches combining gas exchange with machine learning approaches to confocal, thermal and fluorescence imaging hold promise for ushering in an unbiased statistical approach to photosynthetic biology.

## Introduction

Gas exchange measurement systems provide unbiased estimates of transpiration (*E*, mol m^-2^ s^-1^) and assimilation (*A*, μmol m^-2^ s^-1^), yet it has long been appreciated that quantities calculated from these fundamental fluxes may be biased by an underlying distribution of stomatal apertures that usually remains unknown (Laisk, 1983; van Kraalingen, 1990; Buckley *et al*., 1997). Despite a long history of research into the causes and effects of stomatal distributions, questions regarding the diagnosis, magnitude, and frequency of distributional bias in gas exchange calculations remain unresolved (Pospíšilová & Šantrůček, 1994; Mott & Buckley, 1998). More recently, experimental evidence has emerged that a standard approximation in the calculation of stomatal conductance – that internal leaf airspaces are saturated with water vapor – can fail (Cernusak *et al*., 2018; Holloway-Phillips *et al*., 2019; Wong *et al*., 2022; Marquez *et al*., 2024; Jain *et al*., 2025; Jolly & Buckley, 2026). Much of this evidence, though not all, comes from gas exchange itself, motivating a thorough re-examination of both explicit and implicit assumptions of the method (Rockwell *et al*., 2022).

Work relevant to the possibility of distributional bias can be broadly grouped into three areas: analyses of the effects of theoretical stomatal distributions on GX calculations (van Kraalingen, 1990; Cheeseman, 1991; Buckley *et al*., 1997; Rockwell, 2024; this study); experiments demonstrating heterogeneity in stomatal aperture (or some proxy) across the leaf surface (Downton *et al*., 1988a,b; Terashima *et al*., 1988; Van Gardingen *et al*., 1989; Beyschlag *et al*., 1992; Mott *et al*., 1993; Mott 1995; Meyer & Genty, 1998; Crawford *et al*., 2025); and experiments reporting environmental sensitivity in a quantity derived from gas exchange that may be sensitive to distributional bias (Ishihara *et al*., 1971; Raschke & Resemann, 1988; Mizokami *et al*., 2015; Cernusak *et al*., 2018; Holloway-Phillips *et al*., 2019; Wong *et al*., 2022; Marquez *et al*., 2024; Hu *et al*., 2026). Across all such studies, Laisk (1983) stands out as the most complete, bringing together observed changes in optically measured stomatal apertures on barley leaves with a mathematical model to show that an experimental pattern of increasing *g*_*m*_with increasing mean stomatal aperture vanished after correcting for distributional bias. Although this study lacked an independent estimate of *g*_*m*_, this is hardly a criticism as a lack of independent information to validate gas exchange derived quantities renders many tests of the fundamental assumptions of the method equivocable.

In one such test, Sharkey *et al*. (1982) used a dual gas exchange system that measured both sides of an amphistomatous leaf (*Gossypium hirsutum, Xanthium strumarium*) under conditions of zero net assimilation from the lower cuvette air stream, such that lower *ci* could be assuemd to be equal to lower *c*_*a*_. Upper leaf *c*_*i*_ closely tracked the directly measured *c*_*i*_ at the lower surface over a wide range of *c*_*a*_, irradiance, and VPD, a result interpreted as validating the assumption of saturation (Gaastra, 1959) used to calculate upper *c*_*i*_. Yet, at high VPD the relationship between *A* and upper *c*_*i*_ deviated strongly from the expected *A/c*_*i*_ path. Although the deviations were attributed to measurement errors at low *g*_*s*_ (Sharkey *et al*., 1982), similar declines in *A* at nearly constant *c*_*i*_ have at other times been interpreted as signaling a decline in carboxylation efficiency at high VPD (reviewed in Beyschlag *et al*., 1992), or as evidence of unsaturation (Wong *et al*., 2022).

Alternatively, declines in *A* at nearly constant *c*_*i*_ have been attributed to ‘patchy’ stomatal behavior in response to VPD and exogenous ABA (Downton *et al*., 1988a,b; Terashima *et al*., 1988; Beyschlag *et al*., 1992; Mott 1995). The mechanism is intuitive: as the ‘closed’ area of the leaf surface increases, the estimate of *A* over the ‘open’ leaf area becomes increasingly diluted by normalization to the entire leaf surface. Because *A* and *E* appear in a ratio in the calculation of *c*_*i*_ that effectively removes the dilution effect of area normalization, the standard gas exchange calculation of *c*_*i*_ provides an unbiased estimate for the ‘active’ (open stomata) leaf area, but not the whole leaf. In this case, observed values of *A* and *c*_*i*_ reference different portions of the leaf surface, and are incompatible. While the importance of such patchiness as a confounding variable in gas exchange remains unresolved (Rockwell *et al*., 2022), some reports based on imaging fluorescence argued that *A* is generally unimodal (Meyer & Genty, 1998) across leaf surfaces, and therefore any bias was bound to be small (Cheeseman, 1991).

Buckley *et al*. (1997) took a more nuanced position, concluding that skewed distributions cut-off by the zero bound (‘triangular’) can occur in real leaves and cause large biases, as shown for crabapple (*Malus dolgo*) leaves fed ABA. For this work, error was quantified as the ratio of observed assimilation relative to the value of *A* expected from GX *c*_*i*_ and a model of assimilation (von Caemmerer & Farquhar, 1981). Although consistent with the way errors were defined by Terashima *et al*. (1988), regarding *A* as the source of error is counter-intuitive as both *A* and *E* are directly measured as average quantities for the area of the cuvette independent of any assumptions about saturation or stomatal distributions. For *c*_*i*_ to be considered ‘true’ in this context requires a change in the area basis from that of the cuvette to a sub-region regarded as ‘active.’ Clearly the former is better defined.

The representation of error is important as it can influence the interpretation of *A*/*c*_*i*_ curve dynamics during gas exchange measurements. It has been suggested that downward deviations from the expected *A*/*c*_*i*_ curve should be interpreted as errors in *A* induced by patchy behavior, while falling *c*_*i*_ at constant *A* points to unsaturation of the leaf air space (Marquez *et al*., 2024). The guiding assumption appears to be that given a trajectory in *A/c*_*i*_ space, the conserved quantity is likely correct, and the apparently deviating one artifactual. In a related example, an assumption that saturation holds for mild ranges of VPD allowed attribution of *A*/*c*_*i*_ changes to variable *g*_*m*_ (HU *et al*., 2026). Given the difficulty of both determining stomatal distributions and accounting for their effects on gas exchange, as in Laisk (1983), gas exchange practitioners have had to fall back on such empirical guidelines.

In this study, the effects of stomatal distributions on gas exchange calculations are explored by solving the equations of gas exchange areole by areole as well as at the standard cuvette scale. Of interest are the concurrent ranges and directions of errors as they occur across calculated variables, as well as the possible anomalous trajectories produced in *A*/*c*_*i*_ space as distributions shift. Before introducing the model, an analysis is undertaken of the general problem introduced by the mismatch in scale between the physical origin of gas exchange as an areole-scale process, and the spatial averaging introduced by leaf gas exchange cuvettes. Areole conductances rather than those of individual stomata are considered as within an areole lateral diffusion may erase differences in *c*_*i*_ and water vapor mole fraction ω between adjacent substomatal cavities (Laisk, 1983; Terashima *et al*., 1988; Mott & Buckley, 1998).

## Model Development and Analysis

### The orders of operations at the areole and cuvette scales of gas exchange-anisothermal case

Consider the case that the internal air space of a leaf is saturated with water vapor and that temperature, illumination, and intercellular airspace and mesophyll conductance are uniform across the leaf. Neglecting boundary layer and ternary effects (von Caemmerer & Farquhar, 1981), the standard approach to gas exchange analysis relates average leaf quantities in an Ohmic circuit model to define stomatal conductance as,

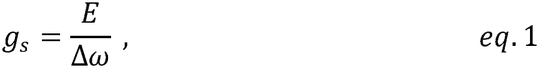

Where *ω* is the dimensionless mole fraction of water vapor in air, and *g*_*s*_ and transpiration *E* share units of mol m^-2^ s^-1^. Gas exchange systems effectively count the change in the number of water and *CO*_*2*_ molecules in the cuvette airstream; normalizing these fluxes by the leaf area within the cuvette defines the average water and *CO*_*2*_ fluxes for the measured leaf surface. Dividing the average water flux by the driving force Δ*ω* yields an average stomatal conductance (*g*_*s*_) per unit leaf area. This average conductance is expected to equal the sum of all the contributions of each individual areole *g*_*s,k*_ to the total conductance per unit leaf area *g*_*s,T*_

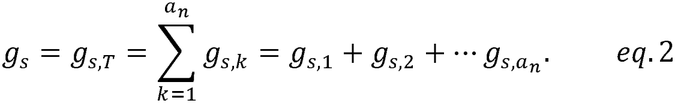

This expectation is conditional on a uniform temperature across the leaf. To see this, start with the definition of each stomata’s individual contribution *E*_*k*_ to *E*, the total transpiration flux reported in gas exchange:

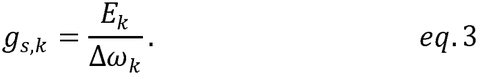

Summing both sides of eq. 3 across all stomata leads to an expression for the total leaf-scale stomatal conductance, *g*_*s,T*_ :

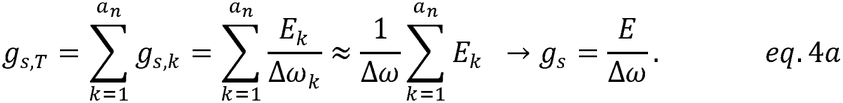

For an effectively uniform temperature and saturation vapor pressure across a leaf, 1/ Δ*ω* is single valued and can be pulled outside the summation; there is no difference between the definitions *g*_*s*_ of scaled up from individual stomates versus gas exchange. Yet, for sufficiently large deviations from mean temperature the approximate equality in eq. 4a can result in badly biased inferences of stomatal conductance from gas exchange.

The distributions of *g*_*s,k*_, Δ*ω*_*k*_, and *E*_*k*_ are of course coupled and not independent. Given perfectly uniform net radiation, boundary layer thicknesses, and material properties across the leaf surface in a gas exchange cuvette, the most likely driver of temperature variations is the latent heat flux λ*E*. In this case, a large *g*_*s,k*_ will result in reduced local areole temperature that lowers the driving force Δ*ω*_*k*_, such that the distribution of *E*_*k*_ across the leaf surface will be more uniform than either *g*_*s,k*_ or Δ*ω*_*k*_. The approximate equality in eq. 4a can be re-written as,

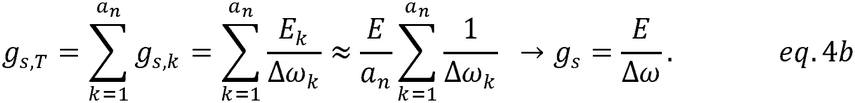

A sufficiently uniform *E*_*k*_ rescues the gas exchange estimate *g*_*s*_, and so *c*_*i*_. However, the greater the efficiency with which sensible heat transport erodes temperature differences between areoles, the less distributional effects will be compensated. This efficiency will depend in turn on the scale of stomatal patchiness. When patches are large, lateral sensible transfer between leaf cells will re-distribute thermal energy less efficiently. When small, heat conduction may be expected to prevent large temperature variations from occurring. Modeling temperature effects then requires accounting for the *spatial* distribution of conductance and is beyond the scope of this analysis. Instead, two limiting cases of thermally isolated areoles and isothermal areoles will be considered. Two middle cases are employed to interpolate how bias shifts between those limits.

#### The orders of operations at the areole and cuvette scales of gas exchange-isothermal case

In gas exchange calculations (henceforth, GX), *c*_*i*_ is defined as the drop from the external ambient mole fraction *c*_*a*_ required for the diffusion of the observed *CO*_*2*_ flux through the stomatal pores,

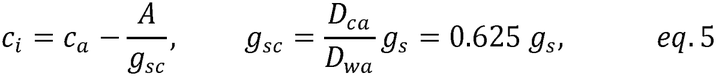

where *D*_*ca*_*/D*_*wa*_ is the ratio of the diffusivities of *CO*_*2*_ and water vapor in air. At the individual areole scale, the draw down of *CO*_*2*_ through the pores is,

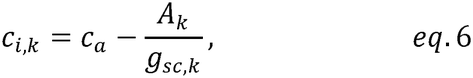

Where *A*_*k*_ is the contribution to *A* from the *k*^th^ areole, both in mol m^-2^ leaf area s^-1^. The up-scaled version of eq 5 is then,

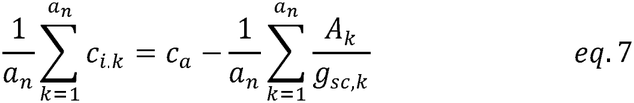

For *c*_*i*_ to satisfy the definition of the average *CO*_*2*_ mole fraction of the intercellular airspace requires that,

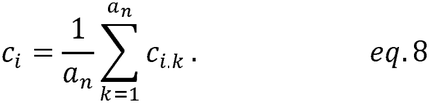

Next, given the definitions,

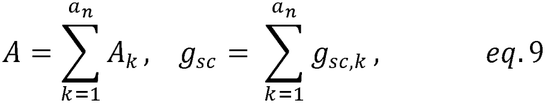

eq. 5 and eq. 7 lead to the condition that for eq. 8 to hold requires,

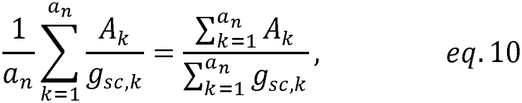

which expands into,

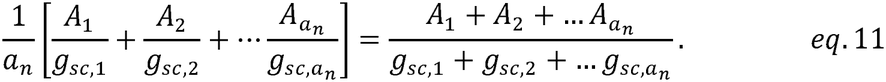

The expanded summations shown in eq. 11 make the issue with eq. 10 clear: The desired equality between the right-hand side (RHS) and left-hand side (LHS) cannot generally hold due to differences in the order of division and summation. The problem is not confined to *c*_*i*_, as the errors will propagate into downstream calculations and be further confounded by similar effects.

##### Stomatal distributions

The distribution γ (*g*) represents the frequency of continuous values of surface conductance normalized to leaf area (*g*, in units for water vapor of mol H_2_O m^-2^ leaf area s^-1^) ranging from zero to infinity. Arbitrary γ are built by adding together contributions with weights α from some number *n* of normal distributions *N* that may differ in both mean μ and variance σ of *g*:

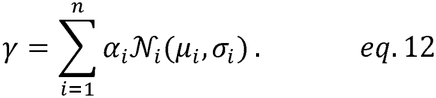

For the simulations here, values of *n* ranging from 1 to 3 were sufficient to generate normal, bimodal, and skewed γ. In general, the sum of the weights need not sum to one. Rather, γ is normalized to γ_*n*_ by *P*, the real part of the integral of γ from zero to infinity:

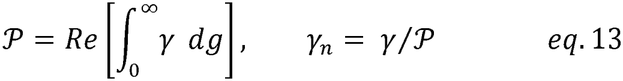

The average conductance for the surface can be found directly by taking the real part of the integral of all possible conductance values weighted by their normalized frequency,

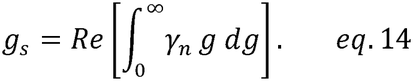

For calculating gas exchange at the areole scale to compare to GX, it is simplest to discretize conductance into a distinct value for each areole across the leaf surface. An areole here is defined as a patch for which internal *c*_*i*_ is sufficiently mixed by lateral diffusion to represent an average value for the attendant stomatal pores. The number of areoles *a*_*n*_ is set to 100: increasing the number to 1000 increased computation time materially without changing the results.

The first step in discretization is to find the specific values of *g* (notated as *y*) that partition the cumulative density function of γ into 100 equal contributions, representing 100 areoles of equal leaf surface area and number of stomata:

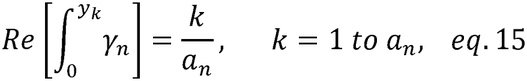

where eq. 15 is solved for all values of the index *k*=1 to *a*_*n*_. The discreet value of *g* for the *k*^th^ areole is then found by integrating the product of *g* and its frequency γ_*n*_ (*g*) between the bounding values *y* that define each areole,

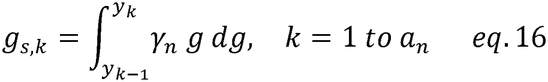

Finally, it can be verified numerically that adding up all the discrete contributions to the leaf surface conductance produces the same value as the integral of the continuous function in eq. 14 (the same value as would be observed by gas exchange),

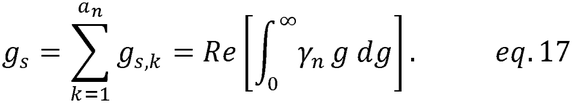

#### Simulations

For both hypostomatous and amphistomatous leaves, discretized distributions of stomatal conductance for each leaf surface are then combined with a model of internal CO_2_ gradients that permits independent fluxes at each leaf surface (Rockwell, 2024), and a photosynthesis model (von Caemmerer & Farquhar, 1981; Buckley *et al*., 1997; parameters adapted from the same source). For the amphistomatous leaves, the simulations model an experiment in which gas exchange for the upper and lower surface is measured independently, and *A* for the lower surface is maintained close to zero by adjustment of the *CO*_*2*_ mole fraction in the lower cuvette airstream (Sharkey et al., 1982; Wong *et al*., 2022), as this provides the analytic basis for detecting unsaturation or changes in the conductance of the intercellular airspace or mesophyll directly from gas exchange.

The resulting set of equations is then solved numerically across all areoles simultaneously, and derived quantities compared to the results of standard gas exchange calculations. Details of the parameter values, systems of equations, and solution procedures are given in Mathematica code provided in Supporting Information Notes S1-S6 (Wolfram Inc., Champaign, IL, USA). As the most important effects are expected to occur in the *V*_*max*_ limited region of the *A/c*_*i*_ curve (Terashima *et al*., 1988), to simplify solution electron transport limitation was neglected. Imposing co-limitation by electron transport shifted the areole-scale relationships of *A*_*k*_ and *c*_*i,k*_, but had no important effects on the pattern or magnitude of predicted errors (Supporting Information Notes S6).

To check temperature effects, areole scale energy balances were calculated independently of the areole scale photosynthesis model, neglecting small effects of +/-2 °C on assimilation rate. To specify absorbed net radiation *R*_*n*_ for the energy balance, the simplifying assumption was made that global latent heat loss equaled global net absorbed radiation, such that the average leaf temperature approached cuvette air temperature. This is the approximate case for cuvette fan speeds employed to eliminate important effects of boundary layer resistances. The areole scale energy balance for a leaf with stomata on the upper *u* and lower *l* surfaces takes the general form,

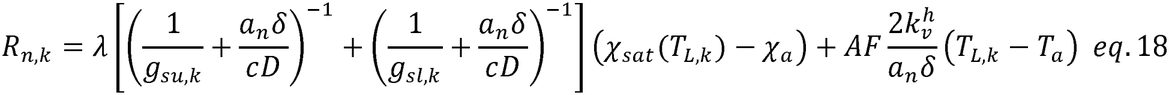

Combined with an analytic approximation for saturated mole fraction *χ*_*sat*_ (Rockwell *et al*., 2014), the energy balance can be solved for the areole scale leaf temperature *T*_*L,k*_. The effects of smoothing leaf temperature by lateral sensible heat transport on the predicted bias was studied by introducing an empirical area-factor (*AF*) taking the value of 1 for the thermally isolated areole case, with *AF*>>1 approaching the isothermal case.

#### Quantification of stomatal conductance distribution effects on gas exchange inferences

Derived quantities in GX were compared to the true areole means, with the errors reported as functions of the normalized root mean square error (*NRMSE*) of *g*_*s,k*_ for the relevant leaf surface:

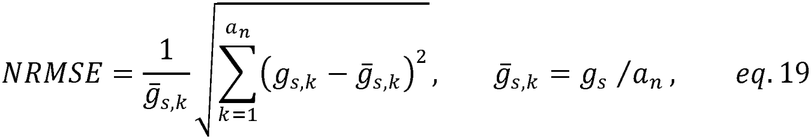

where the average conductance at the areole scale is indicated by an overbar. Errors in gas exchange calculated *c*_*i*_ (eq. 5) for the upper surface are expressed as,

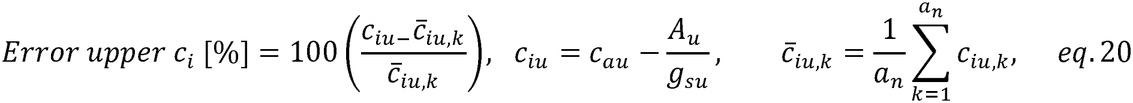

Where the subscript *u* denotes quantities defined for the upper leaf surface. For the lower surface, the experimental constraint that net *A* across the lower surface equals zero defines lower *c*_*i*_ as equal to the ambient *c* of the lower cuvette, *c*_*al*_. The error is then,

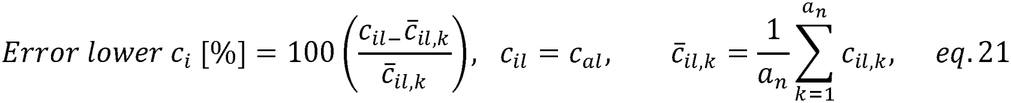

The difference in *c*_*i*_ between the upper and lower surface represents the draw down due to assimilation. In GX, the constraint that all the net flux occurs across the upper leaf surface sets the expectation that Δ*c*_*i*_ = *c*_*iu*_*-c*_*il*_ will always be positive. To intuitively express errors in both sign and magnitude, the ratio of GX to areole quantities is reported,

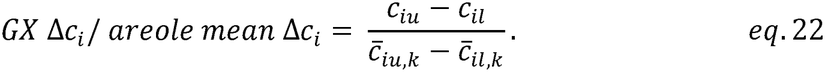

The conductances of the intercellular airspace to CO_2_ in GX and at the areole level are defined by the Parkhurst model for a leaf with homogeneous assimilation rates through the thickness (Parkhurst *et al*., 1988), which for the areole-scale *c*_*i*_ model holds exactly;

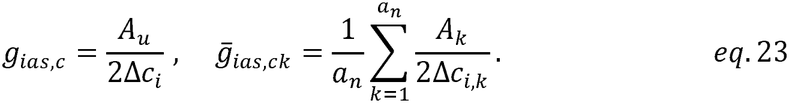

With a prime indicating a true value at the leaf scale, the error is given by,

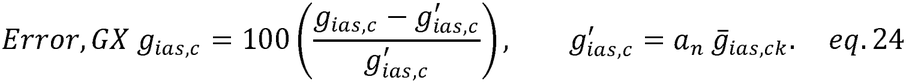

The definitions for the average *c*_*i*_ through the leaf thickness at the leaf (GX) and areole scales respectively are,

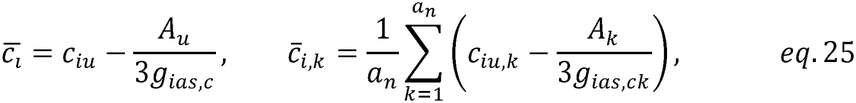

and mesophyll conductance follows as,

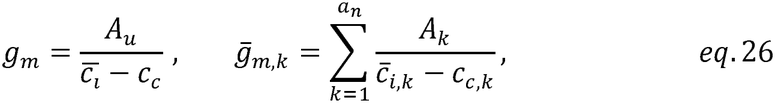

leading to an expression for the error in GX mesophyll conductance *g*_*m*_ as,

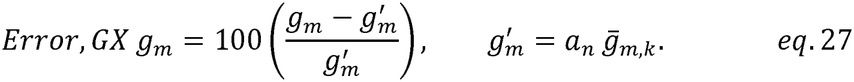

#### Quantification of errors in stomatal conductance for both isothermal and non-isothermal cases

For the isothermal case, if the true values of *g*_*ias,c*_ and *g*_*m*_ are taken as homogenous across a leaf and known from an unbiased reference experiment, then an *apparent* error in currently observed *g*_*su*_ can be estimated. First, inverting the photosynthesis model to predict a new estimate of upper *c*_*i*_ based on *A, c*_*iu,A*_, yields,

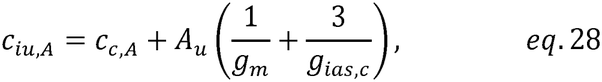

where *c*_*c,A*_ is the estimate of chloroplast CO_2_ mole fraction given by the Farquhar model for *A*_*u*_. *c*_*iu,A*_ leads to an artifactual GX-based “corrected estimate” of the actual *g*_*su*_ with error,

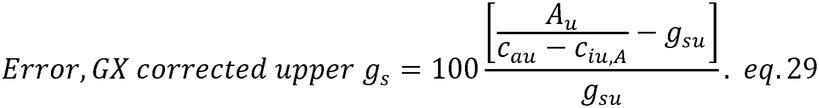

As for the GX calculation of *c* _*iu*_, eq. 19, the calculation of GX corrected *g*_*su*_ (eqs. 28 & 29) involves only unbiased quantities, such that the error arises directly from interactions between the underlying distribution of stomatal apertures and the order of operations in GX calculation. The error in *c*_*il*_ is of a related but different nature, as the constraint of zero net CO_2_ flux from the lower cuvette will only hold exactly at the individual areole scale when all areoles have the same conductance: *c*_*il,k*_*=c*_*al*_ fails the more areole conductance is shifted away from the mean. In Δ*c*_*i*_ and the downstream conductances g_*ias,c*_ and *g*_*m*_ these errors are combined and further exacerbated by additional order of operation effects.

In the non-isothermal case, the stomatal conductance reported by gas exchange does not conform to the true leaf surface average (eq. 4). The error in GX *g*_*s*_ relative to the true *g*_*s*_ for a single surface *s* is reported as,

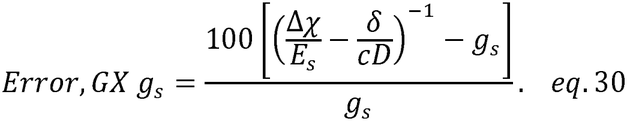

## Results

### Effects on gas exchange calculations of perturbations to a normally distributed reference state Hypostomatous case

The first set of simulations explores five different perturbations to the same initial state: a unimodal normal distribution centered on a mean of 0.6 mol m^-2^ s^-1^. In each simulation, the initial distribution evolves along one of five possible trajectories toward increasing bimodality; the effects of these trajectories on gas exchange calculations are presented in **Fig. 1**. The first two trajectories represent alternative ways mean *g*_*s*_ could decrease toward closure: in trajectory **a-b**, the lower peak of the bimodal distributions becomes increasingly confined around a minimal value of conductance, while in **a-c** the lower mode simply translates across zero, resulting in a more pronounced c-shaped path in *A/c*_*i*_ space. Trajectory **a-d** balances the lower mode behavior of **a-b** with an increasing higher mode such that mean conductance is held constant, resulting in a straight path. **a-e** combines the lower mode of **a-c** with a higher mode that increases in variance as it translates, while **a-f** then confines the lower mode to a slightly higher value to produce a larger upward shift in the mean. While none of the trajectories move into the space above the reference line, this restriction results from the arbitrary choice of an initial normal unimodal reference state: starting at any one of the end states and proceeding toward **a** would create trajectories extending above a reference line passing through any of **b**,**c**,**d**,**e**,**f**.

**Figure 1.**
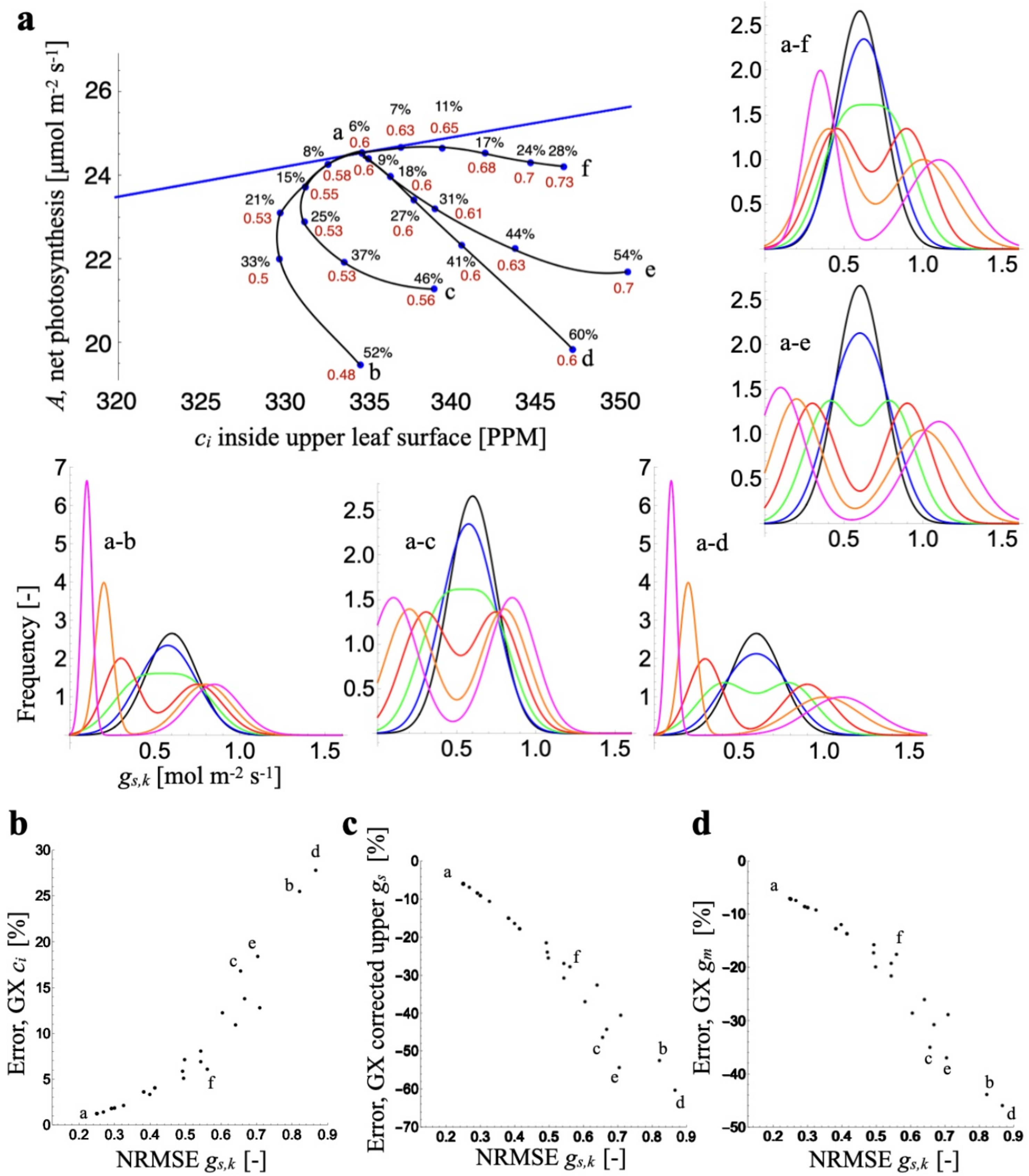
The effect of an increasing dispersion of areole stomatal conductances *g*_*s,k*_ on gas exchange calculations (GX) due to increasingly bimodal distributions of *g*_*s,k*_ for a hypostomatous leaf. **a** Five trajectories in *A/c*_*i*_ space as the distribution of *g*_*s,k*_ evolves from point a on the *A/c*_*i*_ curve (blue line) toward greater dispersion (points b,c,d,e,f). GX stomatal conductance (*g*_*s*_) values are given in red (mol m^-2^ s^-1^) as well as apparent errors in *g*_*s*_ implied by the reference curve (black, percent). The evolution of distributions (black, blue, green, red, orange, magenta) are labelled by the first and last points of each pathway in *A/c*_*i*_ space. **b** Error in the GX calculation of *c*_*i*_ inside the upper leaf surface, as a function of normalized root mean square error (*NRMSE*) of areole upper surface *g*_*s,k*_. **c** Apparent errors in upper leaf surface *g*_*s*_ if ‘corrected’ to the *A/c*_*i*_ curve. **d** Error in the GX estimate of mesophyll conductance *g*_*m*_.

*NRSME* predicted the rank order of errors across the five trajectories in the sequence **f**,**c**,**e**,**b**,**d**, an order that follows the lengths of normal lines from the reference curve to the terminal point. The largest errors were then associated with a sharply decreasing variance of the lower mode (**a-b, a-d**), while in **a-f** a decrease in the variance of a lower mode that remained concentrated near the mean resulted in the lowest *NRMSE* and smallest errors. Increasing *NRMSE* drove increasing overestimes of *c*_*i*_ (**Fig. 1c**), GX corrected under-estimates of true *g*_*s*_ as large as 30% to 60% (**Fig. 1d**), and underestimates of *g*_*m*_ reaching from 25% to almost 50% across the tested trajectories. Note that that direction of error in GX corrected *g*_*s*_ means that apparent unsaturation would develop with *decreasing NRMSE*, or movement *toward* **a** in *A/c*_*i*_ space from any of **b**,**c**,**d**,**e**,**f**.

That distributions remain normal and unimodal as they shift does not guarentee that calculations free of artifacts. Testing the effect of simply increasing the variance for distributions that remain normal and unimodal showed that errors do increase with *NRMSE*, though they remain moderate, as *NRMSE* itself does not exceed 0.5 (**Fig. S1**) versus double that for the bimodal case in **Fig.1**. This result supports the idea that it is the degree of dispersion, rather than the particular shape of a distribution, that directly controls the magnitude of error.

#### Anisothermal hypostomataous case

Incorporating an areole energy balance (**Fig. 2a,b**) makes it clear that temperture effects can be important, shifting the **a-d** trajectory toward the reference curve in *A/c*_*i*_ space (Fig. 2c). For the same sequence of stomatal distributions that maintain a constant true mean of 0.6 mol m^-2^ s^-1^, increasing temperature heterogenity from the isothermal to the thermally isolated areole case biases the stomatal conductance reported by GX downward, with the error reaching 33% at AF=1. The large difference between the thermally isolated and isothermal cases suggests that the spatial distribution of stomatal conductances is imprtant. If the degree of spatial autocorrelation in *g*_*s,k*_ is high and positive, and areoles of similar conductance tend to cluster over a scale of mm to cm, then lateral thermal conduction will be relatively inefficient, tending toward AF 1 to 2 (**Fig. 2d,e)**. For this case, temperature and VPD variations are predicted to reach three degrees Celsius and 0.5 kPa respectively. Conversely, if conductances appear randomly distributed at the areole scale, or, even better, negatively spatially autocorrelated such that high values tend to neighbor low values, then the length scale of a few 100s of microns is similar to that of the through the leaf thickness; over this distance thermal conduction is expected to compress temperature variations to a few tenths of a degree celsius (Rockwell *et al*., 2014), approaching the isothermal case (AF > 100). Given that a rigorous accounting of temperature effects requires a spatially explicit model, further analysis here will focus on surveying the potential isothermal effects of stomatal distributions.

**Figure 2.**
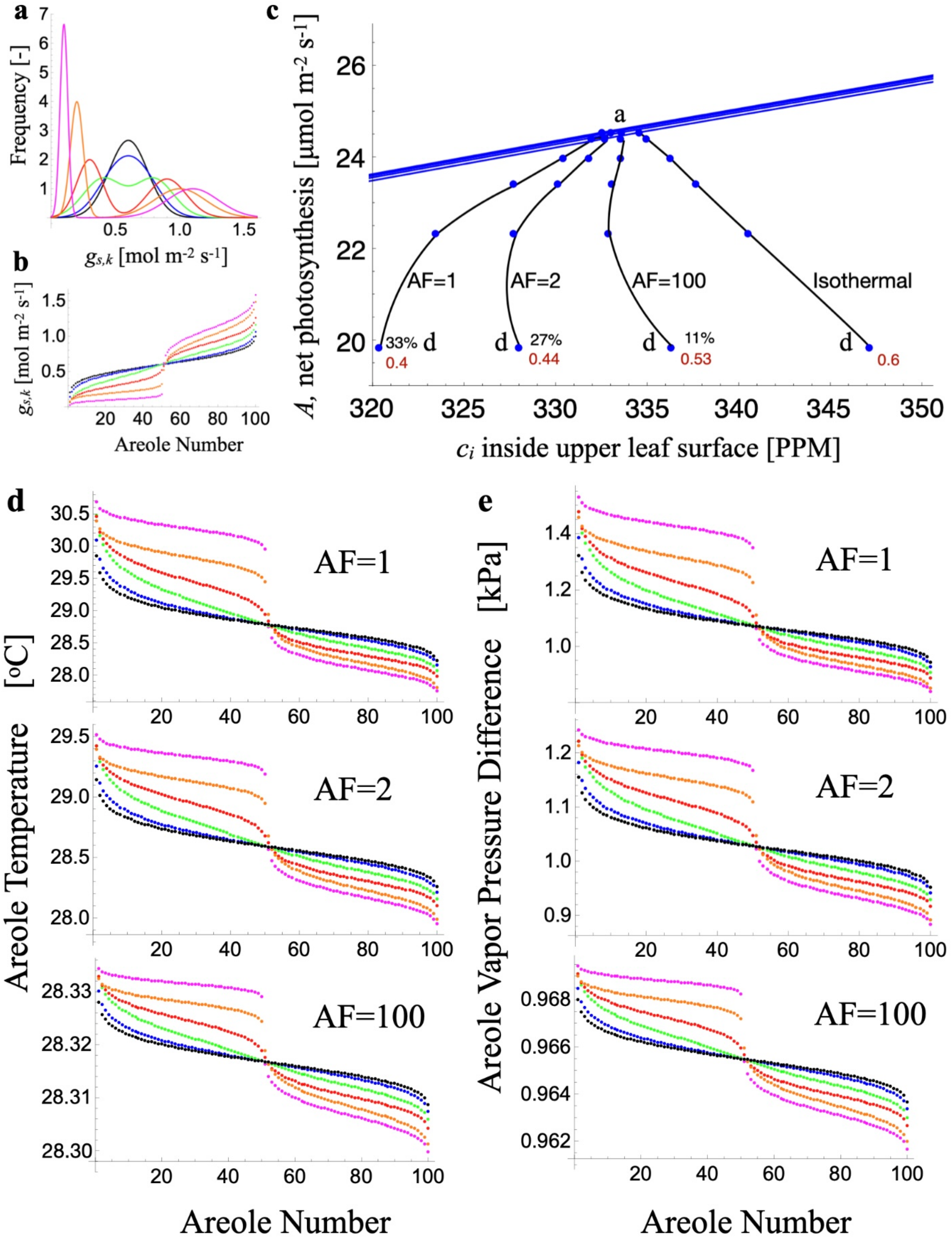
The effect of heterogenous areole temperatures on gas exchange errors in a hypostomatous leaf. Stomatal conductance frequency distributions **a** and at the areole scale **b** are unchanged from the trajectory a-d shown in **Fig. 1.** In **c**, the trajectory a-d evolves differently in *A/c*_*i*_ space depending on how well sensible transport in the plane of the leaf surface can erase latent heat induced temperature differences, from the infinitely efficient isothermal case to the thermally isolated case of no lateral sensible dissipation (AF=1); black percentages are the errors of gas exchange reported *g*_*s*_ relative to the true value of 0.6 mol m ^-2^ s^-1^ as correctly observed for the isothermal case. Across all three temperature scenarios, the distribution of temperature **d** and VPD **e** in relation to *g*_*s,k*_ (as ranked from low to high by areole number) remains the same, with the magnitude of the variations decreasing as AF grows from 1 to 100.

### Amphistomatous cases

Describing how stomatal conductance distributions on the surfaces of amphistomatous leaves interact requires introducing two more ideas: Symmetry and alignment. Assuming equal densities on both surfaces, symmetry/asymmetry describes whether the upper and lower distributions mirror each other or differ. Alignment then describes whether the upper and lower surfaces follow the same rank order across all areoles, with high upper conductance matched to high lower conductance, or are disaligned with high matched to low. These are the limiting cases of a random matching of upper and lower conductances at the areole scale.

An asymmetric-aligned leaf with perturbations on the upper leaf surface, while the lower surface remains fixed in a unimodal normal distribution, is considered first (**Fig. 3**). For the same sequences in distributions as in the hypostomatous case, the amphistomatous response in *A/c*_*i*_ space (**Fig. 3a**) and pattern of errors (**Fig. 3b-g**) were moderated. This was also true for the amphistomatous case with dis-aligned areoles which showed only minor differences from the aligned case (**Fig. S2**).

**Figure 3.**
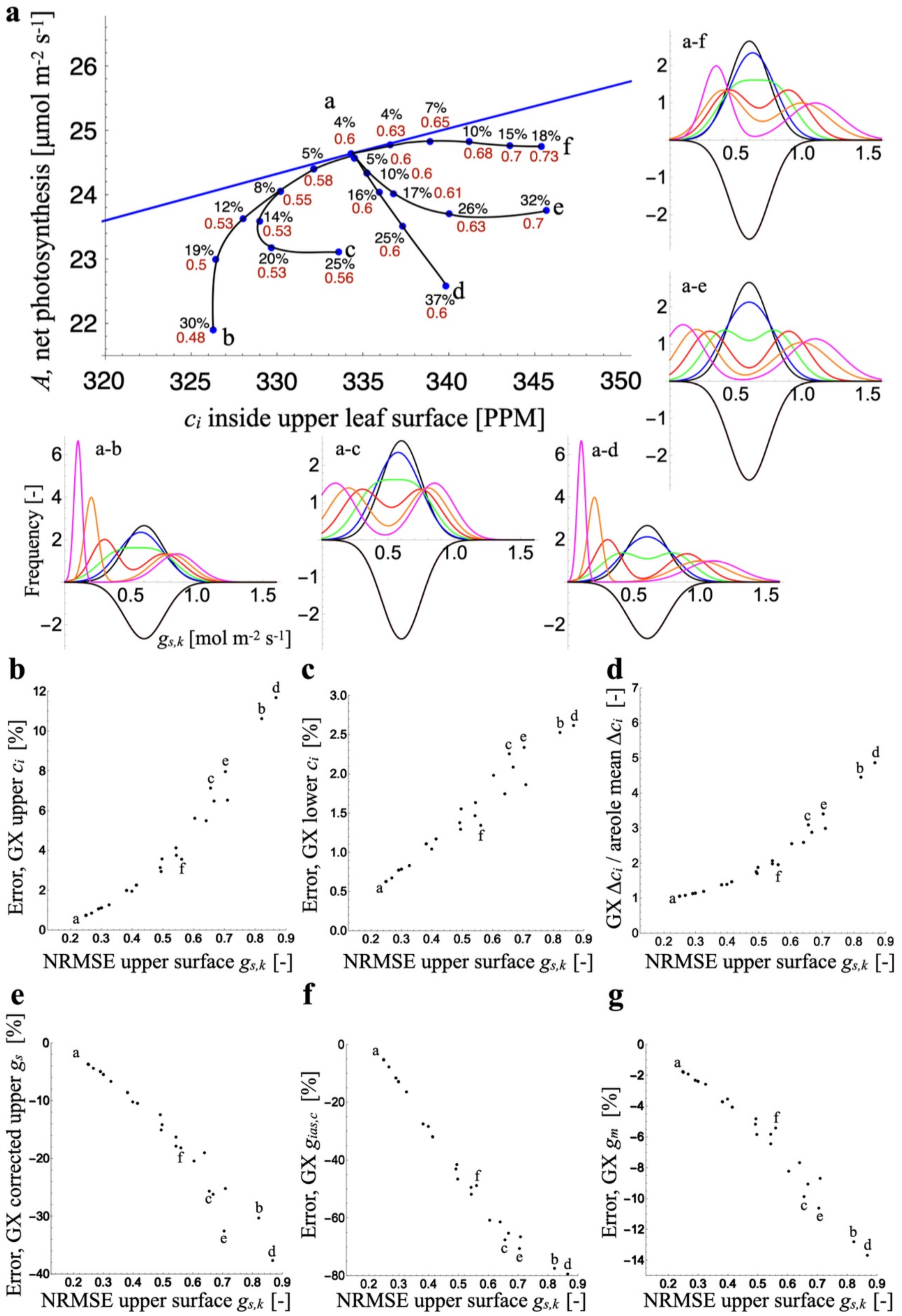
The effect of an increasing dispersion of areole stomatal conductances *g*_*s,k*_ on gas exchange calculations (GX) due to transitions from a normal symmetric to bimodal asymmetric aligned distributions for an amphistomatous leaf. **a** Five trajectories in *A/c*_*i*_ space as the distribution of *g*_*s,k*_ evolves from point a on the *A/c*_*i*_ curve (blue line) toward greater dispersion (points b,c,d,e,f). GX stomatal conductance (*g*_*s*_) values are given in red (mol m^-2^ s^-1^) as well as apparent errors in *g*_*s*_ implied by the reference curve (black, percent). The evolution of distributions (black, blue, green, red, orange, magenta) are labelled by the first and last points of each pathway in *A/c*_*i*_ space. Positive and negative frequencies correspond to the upper and lower leaf surfaces respectively. **b** Error in the GX calculation of *c*_*i*_ inside the upper leaf surface as a function of the normalized root mean square error (*NRMSE*) of upper surface *g*_*s,k*_. **c** Error in the GX estimate of lower *c*_*i*_. **d** GX estimate of Δ*c*_*i*_ between the upper and lower leaf surfaces normalized by mean areole Δ*c*_*i*_. **e** Apparent errors in upper leaf surface *g*_*s*_ if ‘corrected’ to the *A/c*_*i*_ curve. **f** Error in the GX estimate of the conductance to *CO*_*2*_ of the intercellular air space *g*_*ias,c*_. **g** Error in the GX estimate of mesophyll conductance *g*_*m*_.

Repeating the simulations for the symmetric aligned case, with the lower surface evolving in the same manner as the upper surface, resulted in a familiar set of characteristic trajectories in *A/c*_*i*_ space, yet with the magnitude of errors now approaching that of the hypostomatous case (**Fig. 4**). The error in Δ*c*_*i*_ relative to the above fixed lower surface case is however greatly reduced, with the error in lower *c*_*i*_ closely tracking that of the upper surface (**Fig. 4b,c** versus **Fig. 3b,c**), such that they largely offset each other in the calculation of the delta. Symmetry between the leaf surfaces also reduced the error in *g*_*ias,c*_ by half (from a maximum of near 80% to near 40%), even as error in corrected upper *g*_*s*_ and *g*_*m*_ both increased.

**Figure 4.**
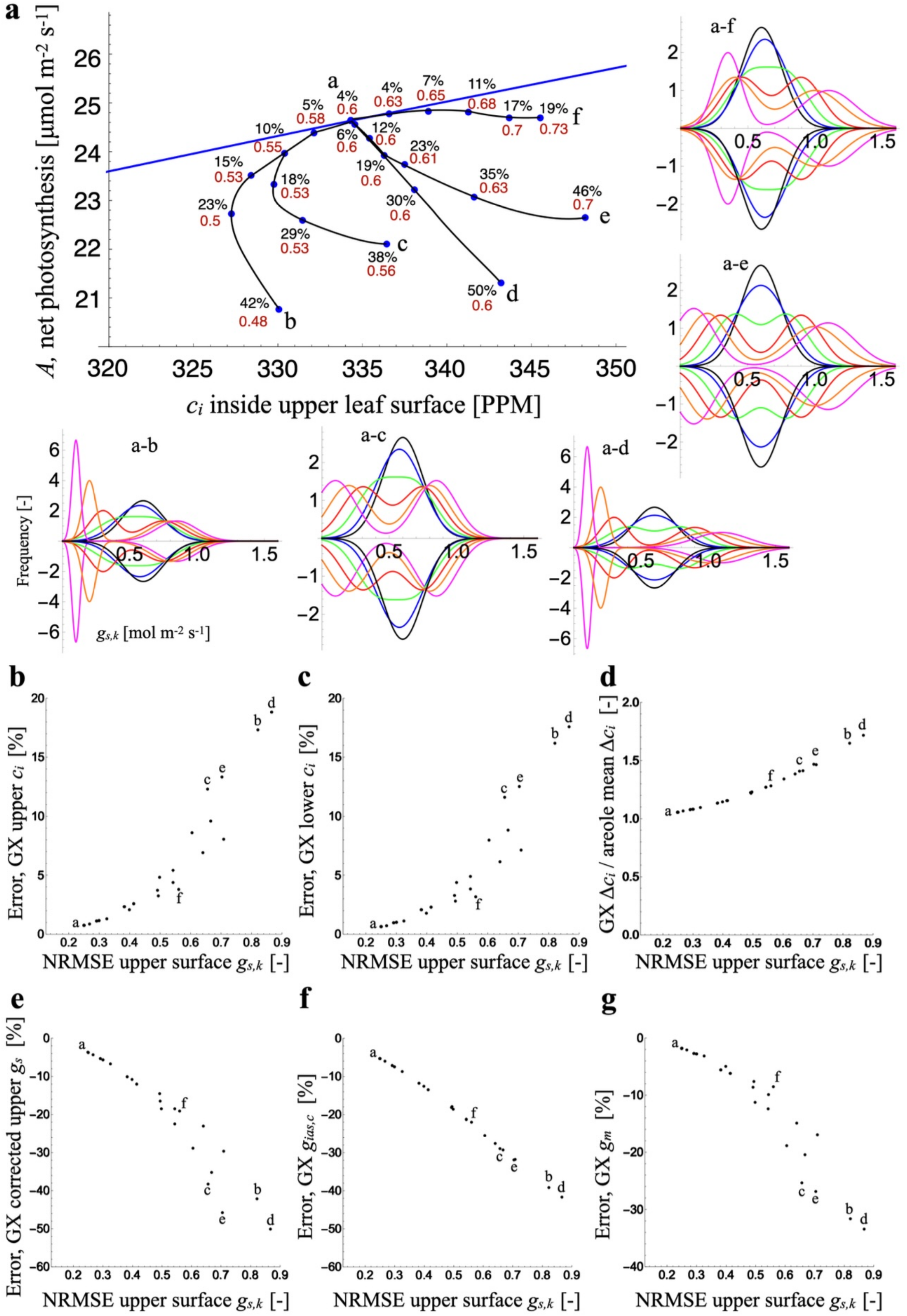
The effect of an increasing dispersion of areole stomatal conductances *g*_*s,k*_ on gas exchange calculations (GX) due to transitions from a normal symmetric to bimodal symmetric aligned distributions for an amphistomatous leaf. **a** Five trajectories in *A/c*_*i*_ space as the distribution of *g*_*s,k*_ evolves from a point a on the *A/c*_*i*_ curve (blue line) toward greater dispersion (points b,c,d,e,f). GX stomatal conductance (*g*_*s*_) values are given in red (mol m^-2^ s^-1^) as well as apparent errors in *g*_*s*_ implied by the reference curve (black, percent). The evolution of distributions (black, blue, green, red, orange, magenta) are labelled by the first and last points of each pathway in *A/c*_*i*_ space. Positive and negative frequencies correspond to the upper and lower leaf surfaces respectively. **b** Error in the GX calculation of *c*_*i*_ inside the upper leaf surface as a function of the normalized root mean square error (*NRMSE*) of upper surface *g*_*s,k*_. **c** Error in the GX estimate of lower *c*_*i*_. **d** GX estimate of Δ*c*_*i*_ between the upper and lower leaf surfaces normalized by mean areole Δ*c*_*i*_. **e** Apparent errors in upper leaf surface *g*_*s*_ if ‘corrected’ to the *A/c*_*i*_ curve. **f** Error in the GX estimate of the conductance to *CO*_*2*_ of the intercellular air space *g*_*ias,c*_. **g** Error in the GX estimate of mesophyll conductance *g*_*m*_.

Beyond these broad similarities in *A/c*_*i*_, individual quantities calculated from gas exchange responded differently to symmetry between the two surfaces in an unintuitive manner, compounded by further interactions between symmetry and alignment (**Fig. S2**,**S3**s. Dis-alignment changed the sign of the errors in lower *c*_*i*_ for both the symmetric and asymmetric cases, yet only in the symmetric case was this accompanied by a change in sign for errors in *g*_*m*_ (**Fig. S3g vs Fig. 4g**).

### Skewness versus bimodality

To explore the contributions of skewness to bias in both hypostomatous and amphistomatous models, sequences of distributions were constructed that remained unimodal even as they generated trajectories in *A/c*_*i*_ space similar to the bimodal cases. For a hypostomatous leaf, comparing the “closing” sequences **a-b** and **a-c** showed that the path that translates across zero (**a-c**) now generated larger errors than the **a-b** path that developed a steep frequency peak at a small value near zero (**Fig. 5b-d**). This difference in behavior from the bimodal case is explained by a large drop in *NRMSE* for the **a-b** path, from a maximum of 0.8 in the bimodal sequences to 0.5, and an increase in the *NRMSE* for **a-c** due to a longer tail of high values of *g*_*s,k*_.

**Figure 5.**
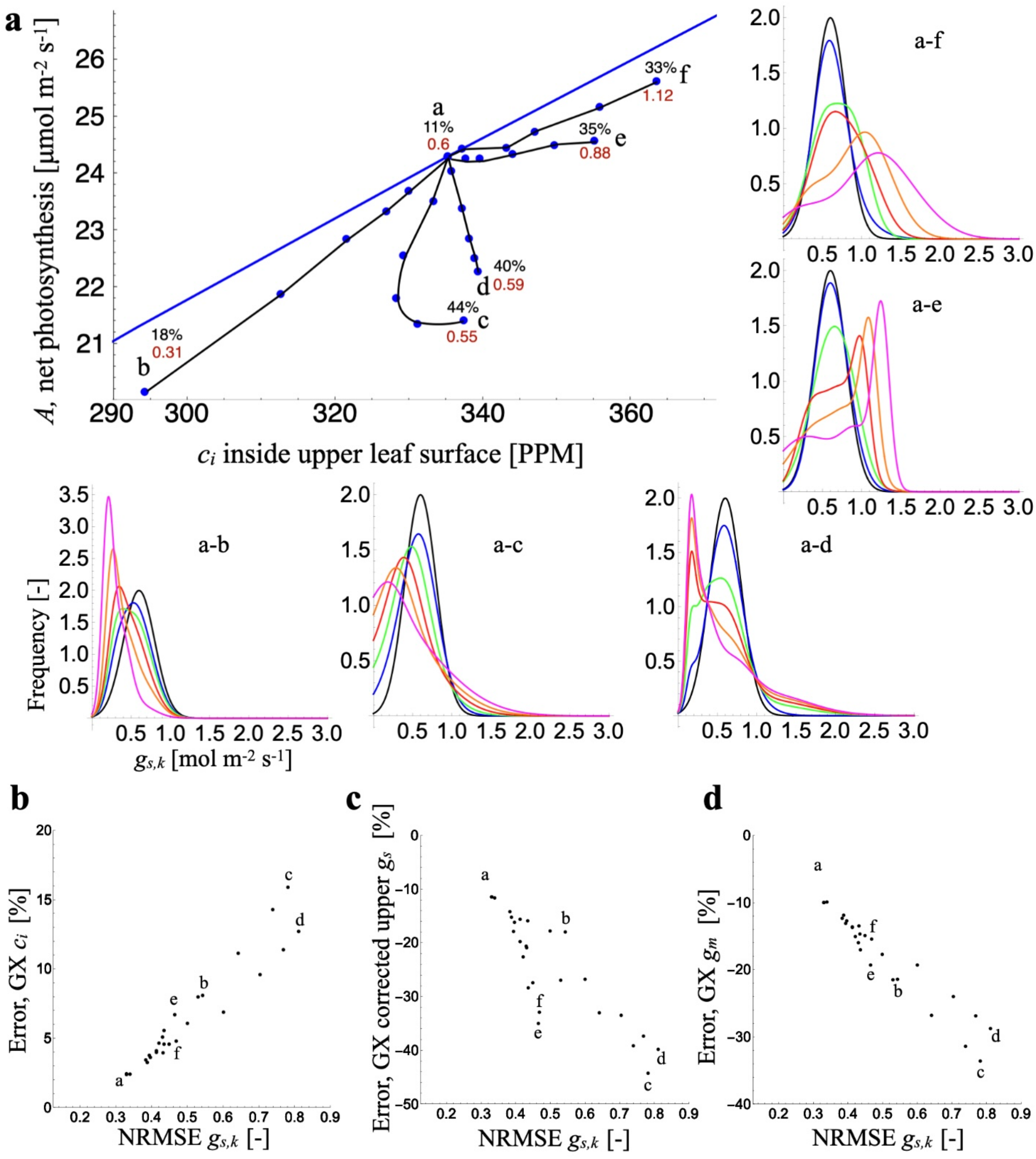
The effect of an increasing dispersion of areole stomatal conductances *g*_*s,k*_ on gas exchange calculations (GX) due to increasingly skewed distributions of *g*_*s,k*_ for a hypostomatous leaf. **a** Five trajectories in *A/c*_*i*_ space as the distribution of *g*_*s,k*_ evolves from a point a on the *A/c*_*i*_ curve (blue line) toward greater dispersion (points b,c,d,e,f). GX stomatal conductance (*g*_*s*_) values are given in red (mol m^-2^ s^-1^) as well as apparent errors in *g*_*s*_ implied by the reference curve (black, percent). The evolution of distributions (black, blue, green, red, orange, magenta) are labelled by the first and last points of each pathway in *A/c*_*i*_ space. **b** Error in the GX calculation of *c*_*i*_ inside the upper leaf surface, as a function of normalized root mean square error (*NRMSE*) of areole upper surface *g*_*s,k*_. **c** Apparent errors in upper leaf surface *g*_*s*_ if ‘corrected’ to the *A/c*_*i*_ curve. **d** Error in the GX estimate of mesophyll conductance *g*_*m*_.

The same sequences of skewed distributions in the hypostomatous case when implemented for a symmetric aligned amphistomatous leaf produced similar behavior and error structure, with only small shifts in magnitude (**Fig. 6**). Disalignment (**Fig. S4** vs **Fig. 6**) caused errors in lower *c*_*i*_ to again change in sign (as in the bimodal **Fig. S3** vs **Fig. 4**), thereby inflating error in Δ*c*_*i*_ and causing errors in *g*_*m*_ to turn positive.

**Figure 6.**
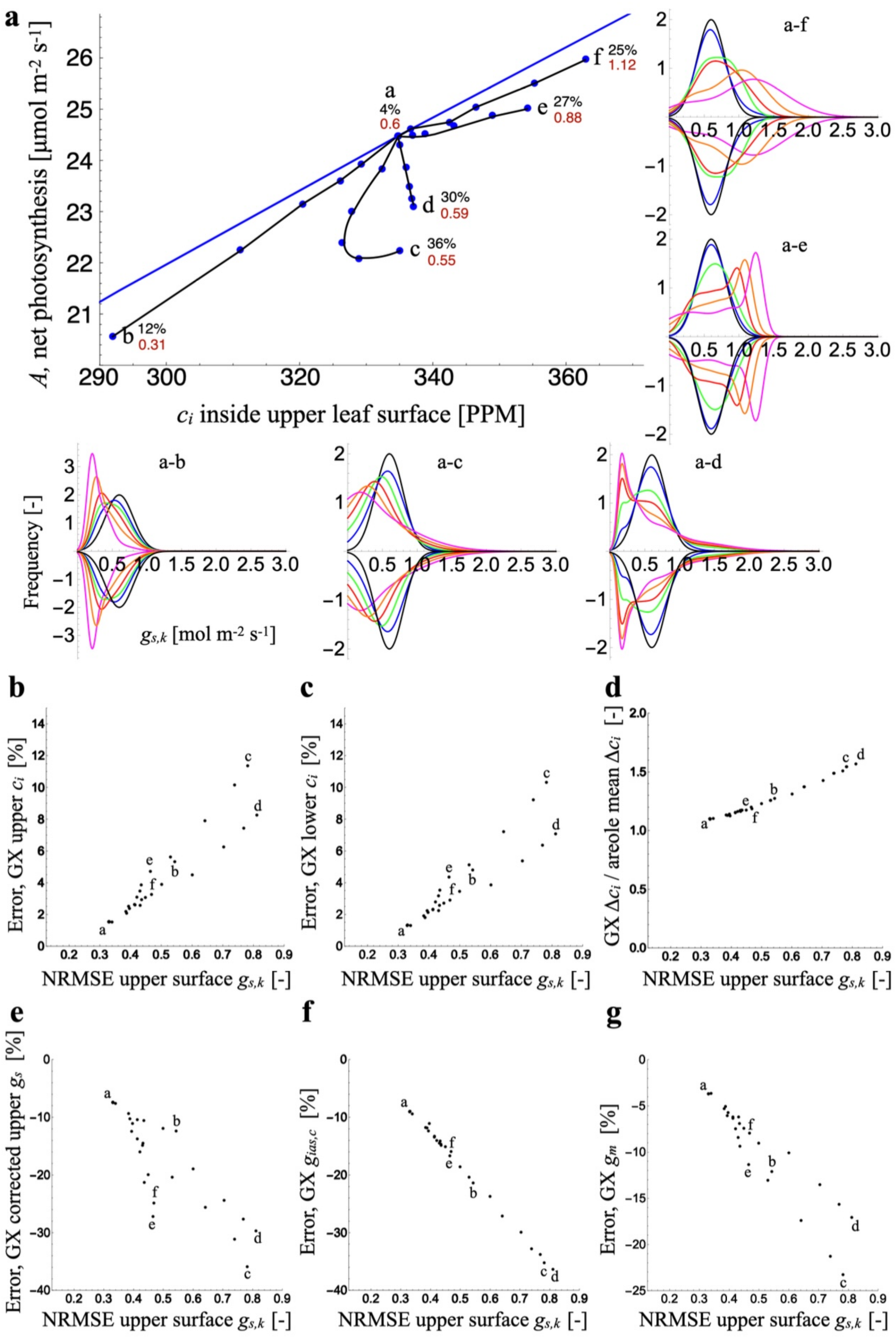
The effect of an increasing dispersion of areole stomatal conductances *g*_*s,k*_ on gas exchange calculations (GX) due to transitions from a normal symmetric to increasingly skewed symmetric aligned distributions for an amphistomatous leaf. **a** Five trajectories in *A/c*_*i*_ space as the distribution of *g*_*s,k*_ evolves from a point a on the *A/c*_*i*_ curve (blue line) toward greater dispersion (points b,c,d,e,f). GX stomatal conductance (*g*_*s*_) values are given in red (mol m^-2^ s^-1^) as well as apparent errors in *g*_*s*_ implied by the reference curve (black, percent). The evolution of distributions (black, blue, green, red, orange, magenta) are labelled by the first and last points of each pathway in *A/c*_*i*_ space. Positive and negative frequencies correspond to the upper and lower leaf surfaces respectively. **b** Error in the GX calculation of *c*_*i*_ inside the upper leaf surface as a function of the normalized root mean square error (*NRMSE*) of upper surface *g*_*s,k*_. **c** Error in the GX estimate of lower *c*_*i*_. **d** GX estimate of Δ*c*_*i*_ between the upper and lower leaf surfaces normalized by mean areole Δ*c*_*i*_. **e** Apparent errors in upper leaf surface *g*_*s*_ if ‘corrected’ to the *A/c*_*i*_ curve. **f** Error in the GX estimate of the conductance to *CO*_*2*_ of the intercellular air space *g*_*ias,c*_. **g** Error in the GX estimate of mesophyll conductance *g*_*m*_.

### Reproduction of apparent inversions in the gradient of CO_*2*_ through the leaf thickness

None of the distributions presented so far can account for the observation by Wong *et al*. (2022) that in some cases lower *c*_*i*_ can be higher than upper *c*_*i*_, creating an apparently non-physical negative Δ*c*_*i*_ that is interpreted as evidence of unsaturation. Experiments in the model showed that high frequencies of near zero areole stomatal conductance was a sufficient condition to produce apparent negative Δ*c*_*i*_, even as long tails of high values in the distributions kept the mean for each surface at ‘open’ levels of *g*_*s*_ (**Figs. 7**,**8**). In the case of an amphistomatous leaf with an upper surface in a stationary right-skewed distribution (**Fig. 7**), and *g*_*su*_ fixed at 0.125 mol m^-2^ s^-1^ (**Fig. 7f**), progressive concentration of the lower distribution near zero turned apparent Δ*c*_*i*_ from a small positive initial value to dramatically negative values touching -40 ppm (**Fig. 7c**). Such large errors arise as the true mean areole Δ*c*_*i*_ becomes a small positive number, such that the sign of GX Δ*c*_*i*_ becomes highly sensitive to overestimates of *c*_*il*_ (**Fig. 7g,h**) that, as they grow, drive dramatic errors in *g*_*ias,c*_.

**Figure 7.**
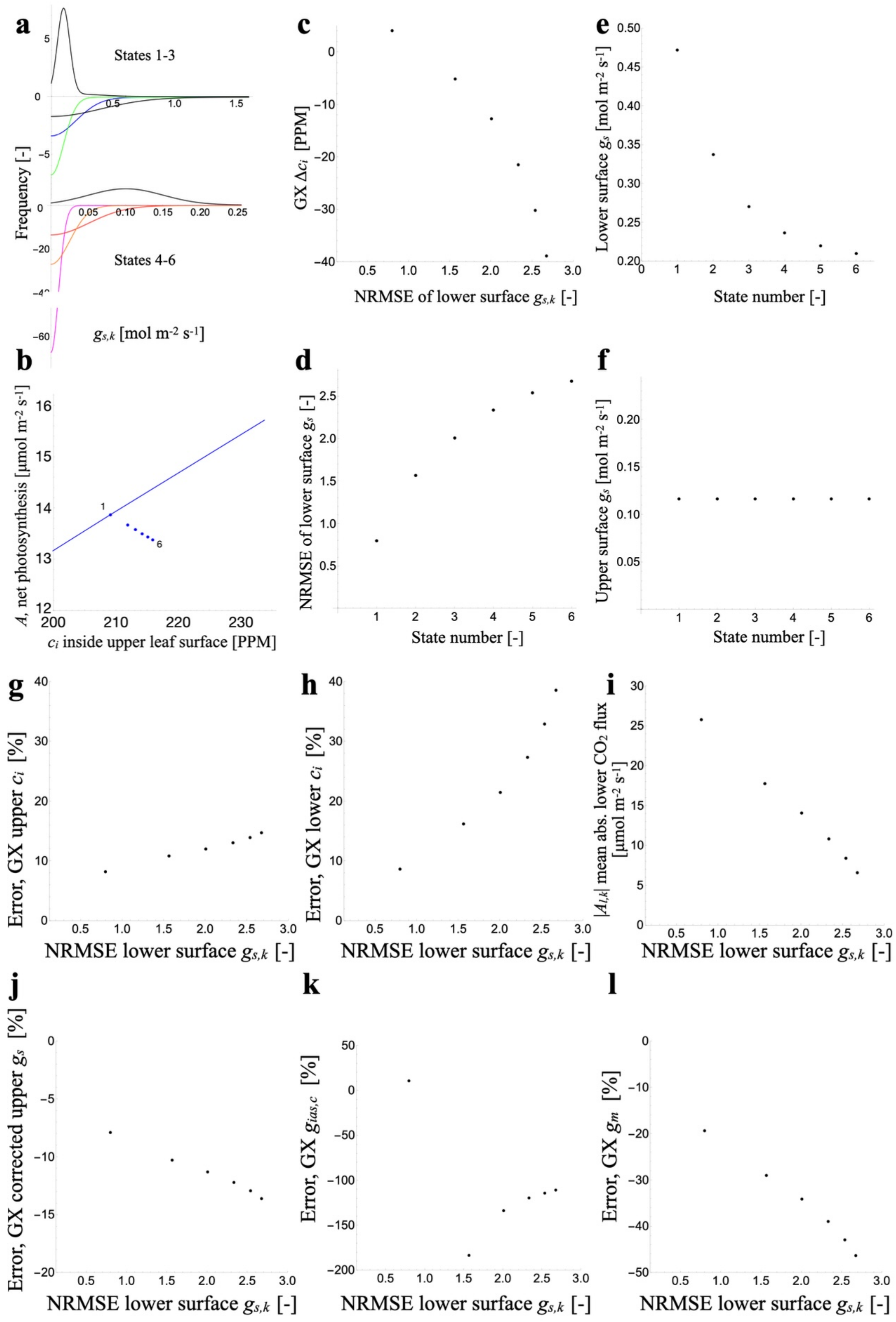
An increasingly negative (inverted) *CO*_*2*_ concentration difference across the internal air space of an amphistomatous leaf as the lower surface moves toward closure. **a** The trajectory of observations in *A/c*_*i*_ space as lower surface *g*_*s,k*_ becomes increasibly concentrated near zero. **b** Frequency distribution of upper surface *g*_*s,k*_ (positive frequencies) and lower (negative frequencies) leaf surfaces. States 1-3 and 4-6 are plotted seperately for scale: State 1 is shown by a black line, 2 blue, 3 green, 4 red, 5 orange, 6 magenta. **c** The difference between GX upper and lower surface *CO*_*2*_ concentrations (*c*_*i,u*_*-c*_*i,l*_), versus Normalized Root Mean Square Error (*NRMSE*) for lower surface *g*_*s,k*_. **e** GX *g*_*s*_ for the lower surface. **f** upper surface GX *g*_*s*_. Negative Δ*c*_*i*_ values are driven by errors in *c*_*i,u*_ (**g)** growing more slowly than the error in *c*_*i,l*_ (**h)** as *NRMSE* increases, and are inversely associated with absolute lower surface fluxes of *CO*_*2*_ (**i)**. Apparent errors in upper leaf surface *g*_*s*_ are small in **j**; errors in the GX estimate of intercellular air space conductance (*g*_*ias,c*_) are discontinuous and diverging (**k)** as Δ*c*_*i*_ crosses zero. Errors in the GX estimate of mesophyll conductance *g*_*m*_ monotonically increase with *NRMSE* (**l)**.

While it may not be intuitive that the lower distribution becoming increasingly concentrated near the zero bound should have such an effect, the errors do follow increasing *NRMSE* for the lower surface, although non-linearly. Physically, it seems important that the experimentally applied GX constraint of zero net assimilation from the lower cuvette does not require that individual areole fluxes in the lower cuvette be zero, and that the magnitude of such fluxes should contribute to error in lower *c*_*i*_. However, such physical intuition is wrong in this case: the mean absolute values of lower areole-scale CO_2_ fluxes *declined* with increasing *NRMSE* and increasingly negative Δ*c*_*i*_ (**Fig. 4i**).

Increasingly negative Δ*c*_*i*_ was also shown to be generated by the combination of a fixed truncated distribution on the lower surface and an upper surface conductance progressively concentrating near zero (**Fig. 8**). This resulted in a very different *A*/*c*_*i*_ trajectory (**Fig. 8a**) than the previous case, with a non-monotonic trend in upper surface *NRMSE* (**Fig. 8c**): for this reason, errors are presented as functions of the sequence of distributions (state number; **Fig. 8d-l**) rather than *NRMSE*. In another departure from the behavior of the previous perturbation (**Fig. 7**), the increasing concentration of areole conductances near zero and resulting growth of errors was accompanied by an *increasing* absolute magnitude of lower surface CO_2_ fluxes, conforming to physical intuition (**Fig. 8i**). Finally, although upper surface *g*_*s*_ did decrease 75% over the sequence of states, from 0.6 to 0.15 mol m^-2^ s^-1^, the final mean value remained far enough from zero that an operator might not suspect the existence of a large population of areole values of *g*_*s,k*_ near zero.

**Figure 8.**
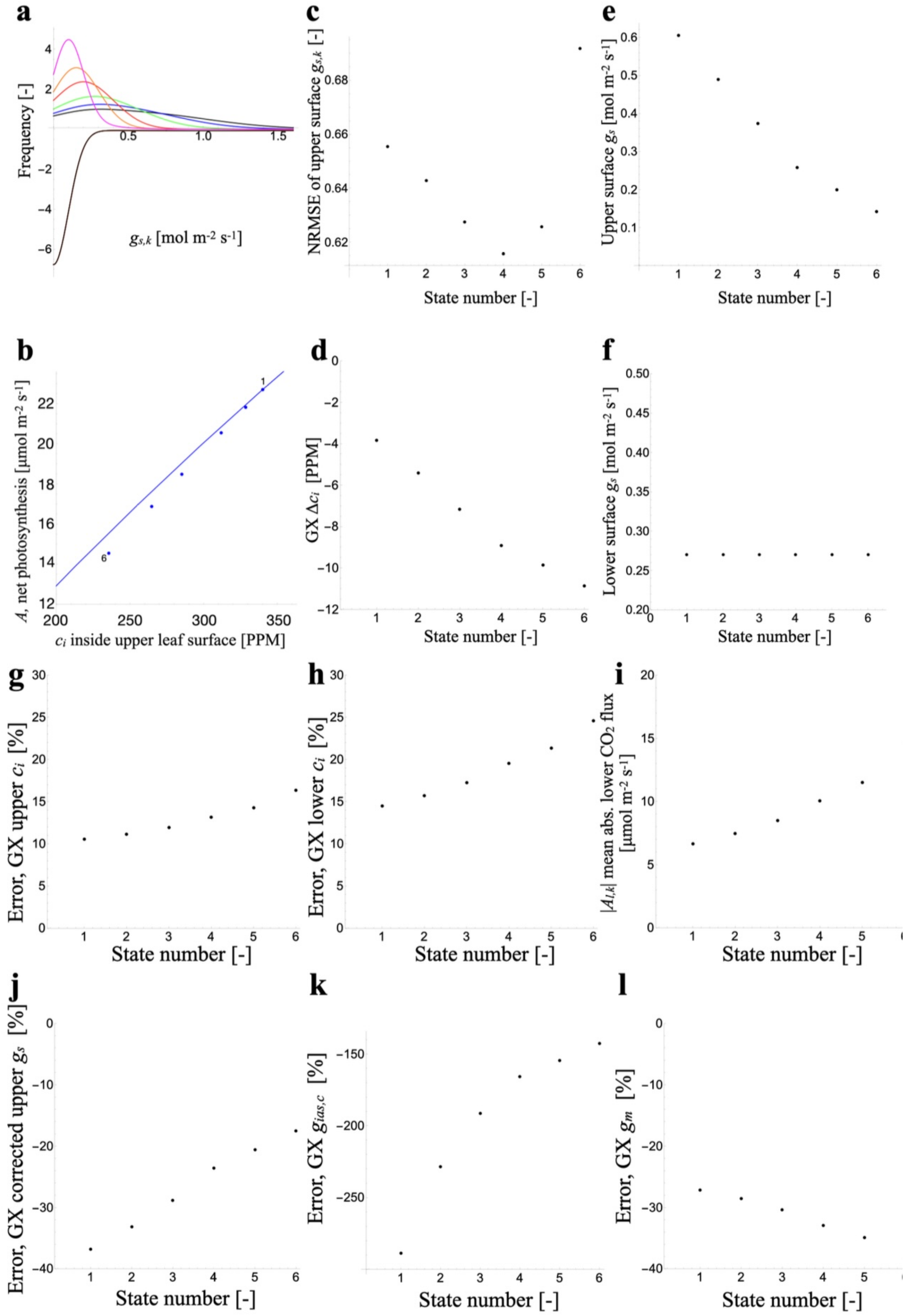
An increasingly negative (inverted) CO_2_ concentration difference in the internal air space as upper leaf surface stomatal conductances (*g*_*s,k*_) moves toward closure. **a** The trajectory of observations in *A/c*_*i*_ space as the distribution of upper leaf *g*_*s,k*_ (positive frequencies) declines and lower surface *g*_*s,k*_ (negative frequencies) remain unchanged, as shown in **b**: State 1 is shown by a black line, 2 blue, 3 green, 4 red, 5 orange, 6 magenta. **c** Upper surface Normalized Root Mean Square Error (*NRMSE*) remains in a narrow range and so fails to explain errors emerging across states. **d** GX Δ*c*_*i*_ follows declines in upper surface GX *g*_*s*_ (**e)**, while GX *g*_*s*_ for the lower surface remains constant (**f**). Negative Δ*c*_*i*_ values are driven by errors in *c*_*i,u*_ (**g)** growing more slowly than the error in *c*_*i,l*_ (**h)** associated with increasing absolute lower surface fluxes of CO_2_ (**i**). Apparent errors in upper leaf surface GX *g*_*s*_ (**j)** and errors in the GX estimate of intercellular air space conductance *g*_*ias,c*_ (**k)** decrease as Δ*c*_*i*_ becomes increasingly negative, while errors in the GX estimate of mesophyll conductance *g*_*m*_ (**l)** monotonically increase.

#### Interactions between temperature and negative Δc_i_

Given the mitigating effects of temperature observed above, the question arises whether the potential for distributional artifacts to drive apparent negative Δ*c*_*i*_ vanishes once the effects of *g*_*s,k*_ on the areole scale energy balance are accounted for. Modeling the strongest expected temperature effect (AF=1; **Fig. S5**) showed that rather than resulting in mitigation, inclusion of the local energy balance amplified the distortions, with the magnitude of negative Δ*c*_*i*_ more than tripling (**Fig. S5f**). This increase in error occurred even as the individual GX observations converged in *A*/*c*_*i*_ space with the reference curve for the initial distribution (**Fig. S5b**). In a real experiment, that that the mean behavior captured by GX followed the expected path would effectively mask the fact that the gas and latent heat fluxes were dominated by a small subset of outlier areoles, as reflected in the temperature and VPD distributions (**Fig. S5c**,**d**).

## Discussion

### Effects of symmetry and alignment on the sign and scale of errors in gas exchange calculations

The similarity between hypostomatous and amphistomatous simulations suggests that the distributional effects shown here for *c*_*i*_ and *A* are qualitatively robust for any arrangement of alignment and symmetry across leaf surfaces. The responses of variables downstream from *A, E* and *c*_*i*_ were not as generalizable, showing strong sensitivities to both symmetry and alignment. Errors in apparent Δ*c*_*i*_, corrected upper *g*_*s*_, and *g*_*m*_ were all inflated by the introduction of asymmetry between the surfaces (Fig. 2 vs 3), while those in *g*_*ias,c*_ moderated. Errors in lower *g*_*s*_ changed sign for the disaligned cases (**S1c, S2c, S3c**), and *g*_*m*_ changed sign for the symmetric disaligned bimodal and skewed cases (**S2g, S3g**), but not the asymmetric case (**S1g**). Such inconsistent results show that while the whole suite of responses may have diagnostic value, individual behaviors appear only weakly informative about the underlying distributions of conductance. One encouraging outcome was that increasing *NRSME* provided a reliable predictor of increasing bias across different distributions. Further progress in this area could be aided by incorporating *NRSME* or similar a measure of the dispersion of *g*_*s,k*_ as a predictor of distributional bias, rather than relying on the shape or location of a distribution to diagnose the potential for error (Cheeseman, 1991; Buckley *et al*, 1997).

### Distributional effects on trajectories in A/ci space

Quantification of error raises the question of whether previously reported *A*/*c*_*i*_ behavior can be accounted for by metrics like *NRMSE*. Most existing studies that measure both *A*/*c*_*i*_ curves and a proxy for stomatal distributions lack the necessary information for quantitative comparisons to be exact, but a new approach combining simultaneous confocal imaging and gas exchange measurement with automated sampling and characterization of stomatal pores (Crawford *et al*., 2025) holds promise for confronting models with data. Ideally, such experiments would check the uniformity of leaf temperature with thermal imaging as well.

For the present, qualitative comparisons are still useful for investigating alternative explanations for *A*/*c*_*i*_ responses. For example, the trajectory **a-c** suggests that distributional bias could account for the *A*/*c*_*i*_ behavior of *Gossypium hirsutum* (cotton) in response to increasing VPD reported by Sharkey *et al*. (1982; Fig. 2). Mott (1995) studied the GX response to ABA of detached leaves of *Malus dolgo* (crabapple, hypostomatous), using pixel intensities from imaging fluorescence as a proxy for stomatal distribution. These experiments showed that initially normal distributions of fluorescence intensity developed high skew toward zero, in a similar movement in *A*/*c*_*i*_ space to the early phases of trajectories **a-b** and **a-c** in **Fig. 1** (compare Figs. 1,2 in Mott, 1995). An hour or more after ABA application, the distributional curves reformed normal distributions at a lower mean, with the resulting paths in *A*/*c*_*i*_ space reversing to **c-a** and **b-a** (Figs 1,2,4,7,8 in Mott, 1995).

Such qualitative comparisons suggest that movement along the trajectories shown here may be expected to occur in either direction, reversing at any point. As noted earlier, all the trajectories in *A*/*c*_*i*_ space shown here extend *below* the reference *A*/*c*_*i*_ curve, none above, as for perturbations to a normal symmetric reference state, this is the only possible direction of movement. Yet, in any real experiment there is no guarantee that the initial state will follow a normal unimodal distribution. For maize under ambient CO_2_, non-saturating light and moderate VPD growth conditions, Crawford *et al*. (2025) found highly right-skewed distributions with a peak at zero.

### Changes in the variance of stomatal aperture distributions can drive apparent responses

A stationary mean due to some stomata opening while others are shutting may seem unparsimonious, or dismissible as a rare pathology, yet the study of Crawford *et al*. (2025) further showed that such trajectories, similar to the **a-d** trajectory, are not exotic. That study exposed maize leaves to a sequence of CO_2_ levels: ambient, low, high, and a return to ambient, finding the same average levels of stomatal conductance under both ambient and elevated CO_2_ treatments, even as the underlying aperture distributions differed in skewness. Under high CO_2_, the frequency of closed stomata increased relative to ambient from 34% to 55%, even as this loss of conductance was compensated for by an increase in the frequency of large apertures (Fig. 6D in Crawford *et al*., 2025). Estimating *NRMSE*, from the product of frequency and average aperture for each bin of the frequency histograms, showed a decline from 0.86 at ambient to 0.6 at low CO_2_, followed by a rise to 1.13 at elevated CO_2_ returning to 0.86 again at ambient. Based on the results given here for a skewed amphistomatous leaf (Fig. 6), such changes in *NRMSE* would be expected to create apparent increases in *g*_*m*_ in repsonse to low CO_2_ of ∼5%, followed by an ∼8% decrease (relative to ambient) at high CO_2_. Relative to the normal unimodal distribution of state **a**, the errors in *g*_*m*_ would rise to 25%. With respect to stomatal conductance, the change in GX corrected *g*_*s*_ for the transitions from ambient to low CO_2_ and from high CO_2_ back to ambient would have implied VPD was of overestimated by 20-25% in the final states, consistent with significant unsaturation.

### Can apparently dysfunctional distributions be explained as a byproduct of stomatal oscillations?

Cuvette level averaging obscures not only the underlying distributions, but also dynamics that could help explain the existence of apparently pathological distributions. Crawford *et al*. (2025) suggested that high frequencies of closed stomata could be symptomatic of oscillations, as has been observed in maize by van den Berg *et al*. (2025). The later study found that about a third of stomata engaged in oscillations at ambient light levels (500 μmol m^-2^ s^-1^), as well as during transitions to saturating light (1500 μmol m^-2^ s^-^1) and a subsequent return to ambient, with individual stomata switching between monotonic/steady and oscillatory behavior across the transitions. As these observations were made on exposed leaf surfaces, this study established that stomatal oscillations occur in whole plants with an intact boundary layer, and are not just a response to the thin boundary layers imposed by high fan speeds during gas exchange (van den Berg *et al*. 2025; Crawford *et al*. 2025).

In other species, both stationary and unidirectional shifts in mean stomatal conductance have been shown to emerge from oscillations at the areole scale (Cardon *et al*., 1994a). In cuvette experiments, oscillations triggered by environmental perturbations usually damp out over time (Cardon *et al*., 1994a,b). Yet, under the dynamic energy loads and fluctuating VPD of natural conditions (*e*.*g*., Singsaas & Sharkey, 1998), complete damping might never occur, and spatially uncorrelated oscillations at the individual pore scale may be common (Mott & Buckley 1998). Kaiser & Kappen (1997) followed the dynamics of *Vicia faba* stomata in a gas exchange cuvette under light microscopy. Oscillations induced by short intermittent dark periods (e.g., 55 min in light followed by 5 min in dark) diminished over days until the stomata became desensitized to the dark interruptions: apparently the stomata ‘learned’ to ignore them. It would be interesting to test whether such adaptation occurs when the timing and duration of dark interruptions is more stochastic. Kaiser & Kappen (2001) suggested, based on observations of *Sambucus nigra* stomata, that stomatal oscillations stem from a failure of partially open stomata to smoothly damp, as transpiration responds in a stepwise fashion to the open/closed transition. However, the maize study of van den Berg *et al*. (2025) reports that, in a transition from ambient to high light, oscillations developed in about a quarter of the stomata already steadily open, suggesting that non-linear feedbacks of *E* on aperture are not required. Nevertheless, oscillations in the nearly closed state may help stomata open rapidly in response to light flecks (Kaiser & Kappen, 2001). In highly dynamic light environments, variability in the strength of damping may mitigate the risk that all stomata within a given area become entrained with a phase poorly matched to variations in light. Such ‘stochastic hedging’ may also be important for leaves at the top of the canopy, where the frequency of insolation varies due to leaf flutter on a time scale of seconds and cloudiness on a scale of minutes to tens of minute (Singsass & Sharkey, 1998).

Oscillations visible at the cuvette scale may be an autocorrelative pathology analogous to epilepsy, with entrainment of large areas into a single frequency of oscillation favored by low light (low average *g*_*s*_) and high VPD (Cardon *et al*., 1994a; Kaiser & Kappen, 2001), although oscillations under high light have been reported as well (Barrs 1971; Bunce 1987). Variations in light or CO_2_ at low VPD can also induce patches of coordinated oscillations (Cardon *et al*., 1994b, with large and small fluctuations co-existing in adjacent areas (Cardon *et al*., 1994a). In amphistomatous leaves, oscillations have been shown to develop independently on the upper and lower surfaces, yet a degree of cross-sensitivity appears to exist: high VPD that drove stomatal closure on the lower surface of *Xanthium strumarium* was accompanied by a sufficient jump in upper surface *g*_*s*_ to increase total leaf conductance (Mott *et al*., 1993).

### Interactions with leaf water potential and mesophyll conductance

More broadly, shifts in stomatal distributions could also contribute to reports of hystersis in the relationship between bulk leaf water potential and stomatal conductance (Gollan *et al*., 1985). For example, in the Crawford *et al*. (2025) CO_2_ experiments in maize, the shift from 34% of stomata closed to 54% closed was compensated by increases in the highest aperture size classes over a just few percent of the leaf: it seems reasonable to expect that *bulk* leaf water potential would have relaxed, creating a hysteretic relation to the unchanged stomatal conductance. Apparent declines in *g*_*m*_ in response to drought and ABA may also be confounded with distributional changes arising from these forcings, producing a pattern in which *g*_*s*_ and *g*_*m*_ decline together (Mizokami *et al*., 2015 and refs therein): notably, here *g*_*m*_ declines with increasing *NRMSE* for all except the amphistomatous symmetric dis-aligned case.

### From individual apertures to leaf level fluxes: the challenge of bridging scales

Simultaneously capturing distributions of stomatal aperture and leaf level gas exchange presents an extraordinary challenge of scale-bridging between stomatal pore-widths on the order of nm to μm, and the area of leaf surface within a cuvette on the order of cm^2^. Thermal and fluorescence imaging come close to bridging these scales, but present additional challenges. West *et al*. (2005) showed that thermal imaging tends to show larger patch sizes than fluorescence imaging over the same area; such thermal ‘blurring’ is expected if lateral sensible heat transport is important but not dominant (i.e., ‘patches’ fall between the thermally isolated and isothermal cases).

Fluorescence intensity can be taken as proxy for stomatal conductance (Mott *et al*., 1993), or, in conjunction with an energy balance and fitted photosynthesis model, used to calculate stomatal conductance directly (e.g., Meyer & Genty, 1988), and commercial fluorescence imaging systems can resolve areas down to a 50 μm x 50 μm pixel size, at the areole scale for many leaves (Heinz Waltz GmbH, Effeltrich, Germany). While straight forward for hypostomatous leaves, amphistomatous leaves present a challenge as fluorescence integrates carbon uptake across both leaf surfaces (Mott *et al*., 1993).

As shown by Laisk (1983) and Kaiser & Kappen (1997), optical microscopy can be combined with gas exchange but is limited by resolution to only a few species. It is also impractical for collecting observations for large numbers of stomata. Crawford et al. (2025) solved both the scale-bridging and observational limits by combining machine learning, confocal imaging and gas exchange in a workflow capable of efficiently assembling distributions for ∼ 500 stomata. Combining such an approach with thermal imaging, and modifications to isolate the gas exchange from amphistomatous leaf surfaces, could provide the quantitative experimental tests required to resolve the spectre of distributional bias in leaf gas exchange.

## Conclusion

The simulations undertaken here demonstrate that the distribution of stomatal conductance at the areole scale can drive important errors in gas exchange calculations in both amphistomatous and hypostomatous leaves. Perturbations to these distributions can result in movements in *A*/*c*_*i*_ space in any direction, and non-physical apparent inversions of the internal CO_2_ gradient. These results motivate further work simultaneously measuring gas exchange, spatial variation in leaf temperature, and areole-scale distributions of stomatal conductance. At issue is whether gas exchange analysis routinely requires correction for distributional effects, or if such effects can be shown to remain safely confined to clearly delineated physicochemical regimes.

## Acknowledgements

This work was supported in part by the NSF-MRSEC (DMR-2011754) and Harvard University.

## Competing interests

None declared

## Data availability

No new data were generated in this study, and all simulated data are available by evaluating the code given in Supporting Information.

## Supporting Information

Additional supporting information may be found online in the Supporting Information section at the end of the article.

**Fig. S1** Trajectory and error due to increasing variance in a unimodal normal distribution.

**Fig. S2** Trajectories and error for a disaligned asymmetric bimodal case.

**Fig. S3** Trajectories and error for a disaligned symmetric bimodal case.

**Fig. S4** Trajectories and error for a disaligned symmetric skewed case.

**Fig. S5** Inverted CO_2_ gradient as supper surface stomata close.

**Notes S1** Sequences of distributions for figures 1-8.

**Notes S2** Mathematica code for anisothermal hypostomatous case.

**Notes S3** Mathematica code for isothermal hypostomatous case.

**Notes S4** Mathematica code for isothermal amphistomatous case.

**Notes S5** Mathematica code for anisothermal amphistomatous case.

**Notes S6** Mathematica code for co-limited A amphistomatous case.

## Notes

### Competing Interest Statement

The authors have declared no competing interest.

