## Supplementary material for "Ghosts in the machine: Shifting distributions of temperature and stomatal aperture manifest as artifactual behavior in leaf gas exchange variables": Notes S1

### Distributions used to generate figures 1-8

##### Note: Code is for aligned distributions by default. To create disaligned versions in Supporting information set values in “alignlist” equal to zero:

```
alignlist = {0, 0, 0, 0, 0, 0};
```

---

#### Figure 1 and Figure 2: Hypostomatous normal unimodal to bimodal

### a-b

```
In[•]:= Dsu1 = 0.5 (PDF[NormalDistribution[.6, 0.15], x]) +
           0.5 (PDF[NormalDistribution[.6, 0.15], x]);
        Dsl1 = 0.01;

In[•]:= Dsu2 = 0.5 (PDF[NormalDistribution[0.5, 0.15], x]) +
           0.5 (PDF[NormalDistribution[.65, 0.15], x]);
        Dsl2 = 0.01;

In[•]:= Dsu3 = 0.5 (PDF[NormalDistribution[.4 , 0.15], x]) +
           0.5 (PDF[NormalDistribution[.7, 0.15], x]);
        Dsl3 = 0.01;

In[•]:= Dsu4 = 0.5 (PDF[NormalDistribution[0.3, 0.1], x]) +
           0.5 (PDF[NormalDistribution[.75, 0.15], x]);
        Dsl4 = 0.01;

In[•]:= Dsu5 = 0.5 (PDF[NormalDistribution[0.2, 0.05], x]) +
           0.5 (PDF[NormalDistribution[.8, 0.15], x]);
        Dsl5 = 0.01;

In[•]:= Dsu6 = 0.5 (PDF[NormalDistribution[0.1, 0.03], x]) +
           0.5 (PDF[NormalDistribution[.85, 0.15], x]);
        Dsl6 = 0.01;

In[•]:= alignlist = {1, 1, 1, 1, 1, 1};

In[•]:= xrange = 1.6;
```

## a-c

```
In[•]:= Dsu1 = 0.5 (PDF[NormalDistribution[.6, 0.15], x]) +
            0.5 (PDF[NormalDistribution[.6, 0.15], x]);
        Dsl1 = 0.5 (PDF[NormalDistribution[.6, 0.15], x]) +
            0.5 (PDF[NormalDistribution[.6, 0.15], x]);
```

```
In[•]:= Dsu2 = 0.5 (PDF[NormalDistribution[0.5, 0.15], x]) +
            0.5 (PDF[NormalDistribution[.65, 0.15], x]);
        Dsl2 = 0.5 (PDF[NormalDistribution[.6, 0.15], x]) +
            0.5 (PDF[NormalDistribution[.6, 0.15], x]);
```

```
In[•]:= Dsu3 = 0.5 (PDF[NormalDistribution[.4 , 0.15], x]) +
            0.5 (PDF[NormalDistribution[.7, 0.15], x]);
        Dsl3 = 0.5 (PDF[NormalDistribution[.6, 0.15], x]) +
            0.5 (PDF[NormalDistribution[.6, 0.15], x]);
```

```
In[•]:= Dsu4 = 0.5 (PDF[NormalDistribution[0.3, 0.15], x]) +
            0.5 (PDF[NormalDistribution[.75, 0.15], x]);
        Dsl4 = 0.5 (PDF[NormalDistribution[.6, 0.15], x]) +
            0.5 (PDF[NormalDistribution[.6, 0.15], x]);
```

```
In[•]:= Dsu5 = 0.5 (PDF[NormalDistribution[0.2, 0.15], x]) +
            0.5 (PDF[NormalDistribution[.8, 0.15], x]);
        Dsl5 = 0.5 (PDF[NormalDistribution[.6, 0.15], x]) +
            0.5 (PDF[NormalDistribution[.6, 0.15], x]);
```

```
In[•]:= Dsu6 = 0.5 (PDF[NormalDistribution[0.1, 0.15], x]) +
            0.5 (PDF[NormalDistribution[.85, 0.15], x]);
        Dsl6 = 0.5 (PDF[NormalDistribution[.6, 0.15], x]) +
            0.5 (PDF[NormalDistribution[.6, 0.15], x]);
```

```
In[•]:= alignlist = {1, 1, 1, 1, 1, 1};
```

```
In[•]:= xrange = 1.6;
```

## a-d

```
In[•]:= Dsu1 = 0.5 (PDF[NormalDistribution[.6, 0.15], x]) +
            0.5 (PDF[NormalDistribution[.6, 0.15], x]);
        Dsl1 = 0.5 (PDF[NormalDistribution[.6, 0.15], x]) +
            0.5 (PDF[NormalDistribution[.6, 0.15], x]);
```

```
In[•]:= Dsu2 = 0.5 (PDF[NormalDistribution[0.5, 0.15], x]) +
            0.5 (PDF[NormalDistribution[.7, 0.15], x]);
        Dsl2 = 0.5 (PDF[NormalDistribution[.6, 0.15], x]) +
            0.5 (PDF[NormalDistribution[.6, 0.15], x]);
```

```
In[•]:= Dsu3 = 0.5 (PDF[NormalDistribution[.4 , 0.15], x]) +
           0.5 (PDF[NormalDistribution[.8, 0.15], x]);
        Dsl3 = 0.5 (PDF[NormalDistribution[.6, 0.15], x]) +
           0.5 (PDF[NormalDistribution[.6, 0.15], x]);

In[•]:= Dsu4 = 0.5 (PDF[NormalDistribution[0.3, 0.1], x]) +
           0.5 (PDF[NormalDistribution[.9, 0.15], x]);
        Dsl4 = 0.5 (PDF[NormalDistribution[.6, 0.15], x]) +
           0.5 (PDF[NormalDistribution[.6, 0.15], x]);

In[•]:= Dsu5 = 0.5 (PDF[NormalDistribution[0.2, 0.05], x]) +
           0.5 (PDF[NormalDistribution[1, 0.2], x]);
        Dsl5 = 0.5 (PDF[NormalDistribution[.6, 0.15], x]) +
           0.5 (PDF[NormalDistribution[.6, 0.15], x]);

In[•]:= Dsu6 = 0.5 (PDF[NormalDistribution[0.1, 0.03], x]) +
           0.5 (PDF[NormalDistribution[1.1, 0.2], x]);
        Dsl6 = 0.5 (PDF[NormalDistribution[.6, 0.15], x]) +
           0.5 (PDF[NormalDistribution[.6, 0.15], x]);

In[•]:= alignlist = {1, 1, 1, 1, 1, 1};

In[•]:= xrange = 1.6;
```

## a-e

```
In[•]:= Dsu1 = 0.5 (PDF[NormalDistribution[.6, 0.15], x]) +
           0.5 (PDF[NormalDistribution[.6, 0.15], x]);
        Dsl1 = 0.5 (PDF[NormalDistribution[.6, 0.15], x]) +
           0.5 (PDF[NormalDistribution[.6, 0.15], x]);

In[•]:= Dsu2 = 0.5 (PDF[NormalDistribution[0.5, 0.15], x]) +
           0.5 (PDF[NormalDistribution[.7, 0.15], x]);
        Dsl2 = 0.5 (PDF[NormalDistribution[.6, 0.15], x]) +
           0.5 (PDF[NormalDistribution[.6, 0.15], x]);

In[•]:= Dsu3 = 0.5 (PDF[NormalDistribution[.4 , 0.15], x]) +
           0.5 (PDF[NormalDistribution[.8, 0.15], x]);
        Dsl3 = 0.5 (PDF[NormalDistribution[.6, 0.15], x]) +
           0.5 (PDF[NormalDistribution[.6, 0.15], x]);

In[•]:= Dsu4 = 0.5 (PDF[NormalDistribution[0.3, 0.15], x]) +
           0.5 (PDF[NormalDistribution[.9, 0.15], x]);
        Dsl4 = 0.5 (PDF[NormalDistribution[.6, 0.15], x]) +
           0.5 (PDF[NormalDistribution[.6, 0.15], x]);
```

```
In[•]:= Dsu5 = 0.5 (PDF[NormalDistribution[0.2, 0.15], x]) +
           0.5 (PDF[NormalDistribution[1, 0.2], x]);
        Dsl5 = 0.5 (PDF[NormalDistribution[.6, 0.15], x]) +
           0.5 (PDF[NormalDistribution[.6, 0.15], x]);

In[•]:= Dsu6 = 0.5 (PDF[NormalDistribution[0.1, 0.15], x]) +
           0.5 (PDF[NormalDistribution[1.1, 0.2], x]);
        Dsl6 = 0.5 (PDF[NormalDistribution[.6, 0.15], x]) +
           0.5 (PDF[NormalDistribution[.6, 0.15], x]);

In[•]:= alignlist = {1, 1, 1, 1, 1, 1};

In[•]:= xrange = 1.6;
```

## a-f

```
In[•]:= Dsu1 = 0.5 (PDF[NormalDistribution[.6, 0.15], x]) +
           0.5 (PDF[NormalDistribution[.6, 0.15], x]);
        Dsl1 = 0.5 (PDF[NormalDistribution[.6, 0.15], x]) +
           0.5 (PDF[NormalDistribution[.6, 0.15], x]);

In[•]:= Dsu2 = 0.5 (PDF[NormalDistribution[0.55, 0.15], x]) +
           0.5 (PDF[NormalDistribution[.7, 0.15], x]);
        Dsl2 = 0.5 (PDF[NormalDistribution[.6, 0.15], x]) +
           0.5 (PDF[NormalDistribution[.6, 0.15], x]);

In[•]:= Dsu3 = 0.5 (PDF[NormalDistribution[.5 , 0.15], x]) +
           0.5 (PDF[NormalDistribution[.8, 0.15], x]);
        Dsl3 = 0.5 (PDF[NormalDistribution[.6, 0.15], x]) +
           0.5 (PDF[NormalDistribution[.6, 0.15], x]);

In[•]:= Dsu4 = 0.5 (PDF[NormalDistribution[0.45, 0.15], x]) +
           0.5 (PDF[NormalDistribution[.9, 0.15], x]);
        Dsl4 = 0.5 (PDF[NormalDistribution[.6, 0.15], x]) +
           0.5 (PDF[NormalDistribution[.6, 0.15], x]);

In[•]:= Dsu5 = 0.5 (PDF[NormalDistribution[0.4, 0.15], x]) +
           0.5 (PDF[NormalDistribution[1, 0.2], x]);
        Dsl5 = 0.5 (PDF[NormalDistribution[.6, 0.15], x]) +
           0.5 (PDF[NormalDistribution[.6, 0.15], x]);

In[•]:= Dsu6 = 0.5 (PDF[NormalDistribution[0.35, 0.1], x]) +
           0.5 (PDF[NormalDistribution[1.1, 0.2], x]);
        Dsl6 = 0.5 (PDF[NormalDistribution[.6, 0.15], x]) +
           0.5 (PDF[NormalDistribution[.6, 0.15], x]);

In[•]:= alignlist = {1, 1, 1, 1, 1, 1};
```

```
In[•]:= xrange = 1.6;
```

### Figure 3 Amphistomatous normal unimodal to bimodal asymmetric

## a-b

```
In[•]:= Dsu1 = 0.5 (PDF[NormalDistribution[.6, 0.15], x]) +
           0.5 (PDF[NormalDistribution[.6, 0.15], x]);
        Dsl1 = 0.5 (PDF[NormalDistribution[.6, 0.15], x]) +
           0.5 (PDF[NormalDistribution[.6, 0.15], x]);

In[•]:= Dsu2 = 0.5 (PDF[NormalDistribution[0.5, 0.15], x]) +
           0.5 (PDF[NormalDistribution[.65, 0.15], x]);
        Dsl2 = 0.5 (PDF[NormalDistribution[.6, 0.15], x]) +
           0.5 (PDF[NormalDistribution[.6, 0.15], x]);

In[•]:= Dsu3 = 0.5 (PDF[NormalDistribution[.4 , 0.15], x]) +
           0.5 (PDF[NormalDistribution[.7, 0.15], x]);
        Dsl3 = 0.5 (PDF[NormalDistribution[.6, 0.15], x]) +
           0.5 (PDF[NormalDistribution[.6, 0.15], x]);

In[•]:= Dsu4 = 0.5 (PDF[NormalDistribution[0.3, 0.1], x]) +
           0.5 (PDF[NormalDistribution[.75, 0.15], x]);
        Dsl4 = 0.5 (PDF[NormalDistribution[.6, 0.15], x]) +
           0.5 (PDF[NormalDistribution[.6, 0.15], x]);

In[•]:= Dsu5 = 0.5 (PDF[NormalDistribution[0.2, 0.05], x]) +
           0.5 (PDF[NormalDistribution[.8, 0.15], x]);
        Dsl5 = 0.5 (PDF[NormalDistribution[.6, 0.15], x]) +
           0.5 (PDF[NormalDistribution[.6, 0.15], x]);

In[•]:= Dsu6 = 0.5 (PDF[NormalDistribution[0.1, 0.03], x]) +
           0.5 (PDF[NormalDistribution[.85, 0.15], x]);
        Dsl6 = 0.5 (PDF[NormalDistribution[.6, 0.15], x]) +
           0.5 (PDF[NormalDistribution[.6, 0.15], x]);

In[•]:= alignlist = {1, 1, 1, 1, 1, 1};

In[•]:= xrange = 1.6;
```

## a-c

```
In[•]:= Dsu1 = 0.5 (PDF[NormalDistribution[.6, 0.15], x]) +
            0.5 (PDF[NormalDistribution[.6, 0.15], x]);
        Dsl1 = 0.5 (PDF[NormalDistribution[.6, 0.15], x]) +
            0.5 (PDF[NormalDistribution[.6, 0.15], x]);
```

```
In[•]:= Dsu2 = 0.5 (PDF[NormalDistribution[0.5, 0.15], x]) +
            0.5 (PDF[NormalDistribution[.65, 0.15], x]);
        Dsl2 = 0.5 (PDF[NormalDistribution[.6, 0.15], x]) +
            0.5 (PDF[NormalDistribution[.6, 0.15], x]);
```

```
In[•]:= Dsu3 = 0.5 (PDF[NormalDistribution[.4 , 0.15], x]) +
            0.5 (PDF[NormalDistribution[.7, 0.15], x]);
        Dsl3 = 0.5 (PDF[NormalDistribution[.6, 0.15], x]) +
            0.5 (PDF[NormalDistribution[.6, 0.15], x]);
```

```
In[•]:= Dsu4 = 0.5 (PDF[NormalDistribution[0.3, 0.15], x]) +
            0.5 (PDF[NormalDistribution[.75, 0.15], x]);
        Dsl4 = 0.5 (PDF[NormalDistribution[.6, 0.15], x]) +
            0.5 (PDF[NormalDistribution[.6, 0.15], x]);
```

```
In[•]:= Dsu5 = 0.5 (PDF[NormalDistribution[0.2, 0.15], x]) +
            0.5 (PDF[NormalDistribution[.8, 0.15], x]);
        Dsl5 = 0.5 (PDF[NormalDistribution[.6, 0.15], x]) +
            0.5 (PDF[NormalDistribution[.6, 0.15], x]);
```

```
In[•]:= Dsu6 = 0.5 (PDF[NormalDistribution[0.1, 0.15], x]) +
            0.5 (PDF[NormalDistribution[.85, 0.15], x]);
        Dsl6 = 0.5 (PDF[NormalDistribution[.6, 0.15], x]) +
            0.5 (PDF[NormalDistribution[.6, 0.15], x]);
```

```
In[•]:= alignlist = {1, 1, 1, 1, 1, 1};
```

```
In[•]:= xrange = 1.6;
```

## a-d

```
In[•]:= Dsu1 = 0.5 (PDF[NormalDistribution[.6, 0.15], x]) +
            0.5 (PDF[NormalDistribution[.6, 0.15], x]);
        Dsl1 = 0.5 (PDF[NormalDistribution[.6, 0.15], x]) +
            0.5 (PDF[NormalDistribution[.6, 0.15], x]);
```

```
In[•]:= Dsu2 = 0.5 (PDF[NormalDistribution[0.5, 0.15], x]) +
            0.5 (PDF[NormalDistribution[.7, 0.15], x]);
        Dsl2 = 0.5 (PDF[NormalDistribution[.6, 0.15], x]) +
            0.5 (PDF[NormalDistribution[.6, 0.15], x]);
```

```
In[•]:= Dsu3 = 0.5 (PDF[NormalDistribution[.4 , 0.15], x]) +
           0.5 (PDF[NormalDistribution[.8, 0.15], x]);
        Dsl3 = 0.5 (PDF[NormalDistribution[.6, 0.15], x]) +
           0.5 (PDF[NormalDistribution[.6, 0.15], x]);

In[•]:= Dsu4 = 0.5 (PDF[NormalDistribution[0.3, 0.1], x]) +
           0.5 (PDF[NormalDistribution[.9, 0.15], x]);
        Dsl4 = 0.5 (PDF[NormalDistribution[.6, 0.15], x]) +
           0.5 (PDF[NormalDistribution[.6, 0.15], x]);

In[•]:= Dsu5 = 0.5 (PDF[NormalDistribution[0.2, 0.05], x]) +
           0.5 (PDF[NormalDistribution[1, 0.2], x]);
        Dsl5 = 0.5 (PDF[NormalDistribution[.6, 0.15], x]) +
           0.5 (PDF[NormalDistribution[.6, 0.15], x]);

In[•]:= Dsu6 = 0.5 (PDF[NormalDistribution[0.1, 0.03], x]) +
           0.5 (PDF[NormalDistribution[1.1, 0.2], x]);
        Dsl6 = 0.5 (PDF[NormalDistribution[.6, 0.15], x]) +
           0.5 (PDF[NormalDistribution[.6, 0.15], x]);

In[•]:= alignlist = {1, 1, 1, 1, 1, 1};

In[•]:= xrange = 1.6;
```

## a-e

```
In[•]:= Dsu1 = 0.5 (PDF[NormalDistribution[.6, 0.15], x]) +
           0.5 (PDF[NormalDistribution[.6, 0.15], x]);
        Dsl1 = 0.5 (PDF[NormalDistribution[.6, 0.15], x]) +
           0.5 (PDF[NormalDistribution[.6, 0.15], x]);

In[•]:= Dsu2 = 0.5 (PDF[NormalDistribution[0.5, 0.15], x]) +
           0.5 (PDF[NormalDistribution[.7, 0.15], x]);
        Dsl2 = 0.5 (PDF[NormalDistribution[.6, 0.15], x]) +
           0.5 (PDF[NormalDistribution[.6, 0.15], x]);

In[•]:= Dsu3 = 0.5 (PDF[NormalDistribution[.4 , 0.15], x]) +
           0.5 (PDF[NormalDistribution[.8, 0.15], x]);
        Dsl3 = 0.5 (PDF[NormalDistribution[.6, 0.15], x]) +
           0.5 (PDF[NormalDistribution[.6, 0.15], x]);

In[•]:= Dsu4 = 0.5 (PDF[NormalDistribution[0.3, 0.15], x]) +
           0.5 (PDF[NormalDistribution[.9, 0.15], x]);
        Dsl4 = 0.5 (PDF[NormalDistribution[.6, 0.15], x]) +
           0.5 (PDF[NormalDistribution[.6, 0.15], x]);
```

```
In[•]:= Dsu5 = 0.5 (PDF[NormalDistribution[0.2, 0.15], x]) +
            0.5 (PDF[NormalDistribution[1, 0.2], x]);
        Dsl5 = 0.5 (PDF[NormalDistribution[.6, 0.15], x]) +
            0.5 (PDF[NormalDistribution[.6, 0.15], x]);

In[•]:= Dsu6 = 0.5 (PDF[NormalDistribution[0.1, 0.15], x]) +
            0.5 (PDF[NormalDistribution[1.1, 0.2], x]);
        Dsl6 = 0.5 (PDF[NormalDistribution[.6, 0.15], x]) +
            0.5 (PDF[NormalDistribution[.6, 0.15], x]);

In[•]:= alignlist = {1, 1, 1, 1, 1, 1};

In[•]:= xrange = 1.6;
```

## a-f

```
In[•]:= Dsu1 = 0.5 (PDF[NormalDistribution[.6, 0.15], x]) +
            0.5 (PDF[NormalDistribution[.6, 0.15], x]);
        Dsl1 = 0.5 (PDF[NormalDistribution[.6, 0.15], x]) +
            0.5 (PDF[NormalDistribution[.6, 0.15], x]);

In[•]:= Dsu2 = 0.5 (PDF[NormalDistribution[0.55, 0.15], x]) +
            0.5 (PDF[NormalDistribution[.7, 0.15], x]);
        Dsl2 = 0.5 (PDF[NormalDistribution[.6, 0.15], x]) +
            0.5 (PDF[NormalDistribution[.6, 0.15], x]);

In[•]:= Dsu3 = 0.5 (PDF[NormalDistribution[.5 , 0.15], x]) +
            0.5 (PDF[NormalDistribution[.8, 0.15], x]);
        Dsl3 = 0.5 (PDF[NormalDistribution[.6, 0.15], x]) +
            0.5 (PDF[NormalDistribution[.6, 0.15], x]);

In[•]:= Dsu4 = 0.5 (PDF[NormalDistribution[0.45, 0.15], x]) +
            0.5 (PDF[NormalDistribution[.9, 0.15], x]);
        Dsl4 = 0.5 (PDF[NormalDistribution[.6, 0.15], x]) +
            0.5 (PDF[NormalDistribution[.6, 0.15], x]);

In[•]:= Dsu5 = 0.5 (PDF[NormalDistribution[0.4, 0.15], x]) +
            0.5 (PDF[NormalDistribution[1, 0.2], x]);
        Dsl5 = 0.5 (PDF[NormalDistribution[.6, 0.15], x]) +
            0.5 (PDF[NormalDistribution[.6, 0.15], x]);

In[•]:= Dsu6 = 0.5 (PDF[NormalDistribution[0.35, 0.1], x]) +
            0.5 (PDF[NormalDistribution[1.1, 0.2], x]);
        Dsl6 = 0.5 (PDF[NormalDistribution[.6, 0.15], x]) +
            0.5 (PDF[NormalDistribution[.6, 0.15], x]);

In[•]:= alignlist = {1, 1, 1, 1, 1, 1};
```

```
In[•]:= xrange = 1.6;
```

### Figure 4 Amphistomatous normal unimodal to bimodal symmetric

## a-b

```
In[•]:= Dsu1 = 0.5 (PDF[NormalDistribution[.6, 0.15], x]) +
           0.5 (PDF[NormalDistribution[.6, 0.15], x]);
        Dsl1 = 0.5 (PDF[NormalDistribution[.6, 0.15], x]) +
           0.5 (PDF[NormalDistribution[.6, 0.15], x]);

In[•]:= Dsu2 = 0.5 (PDF[NormalDistribution[0.5, 0.15], x]) +
           0.5 (PDF[NormalDistribution[.65, 0.15], x]);
        Dsl2 = 0.5 (PDF[NormalDistribution[0.5, 0.15], x]) +
           0.5 (PDF[NormalDistribution[.65, 0.15], x]);

In[•]:= Dsu3 = 0.5 (PDF[NormalDistribution[.4 , 0.15], x]) +
           0.5 (PDF[NormalDistribution[.7, 0.15], x]);
        Dsl3 = 0.5 (PDF[NormalDistribution[.4 , 0.15], x]) +
           0.5 (PDF[NormalDistribution[.7, 0.15], x]);

In[•]:= Dsu4 = 0.5 (PDF[NormalDistribution[0.3, 0.1], x]) +
           0.5 (PDF[NormalDistribution[.75, 0.15], x]);
        Dsl4 = 0.5 (PDF[NormalDistribution[0.3, 0.1], x]) +
           0.5 (PDF[NormalDistribution[.75, 0.15], x]);

In[•]:= Dsu5 = 0.5 (PDF[NormalDistribution[0.2, 0.05], x]) +
           0.5 (PDF[NormalDistribution[.8, 0.15], x]);
        Dsl5 = 0.5 (PDF[NormalDistribution[0.2, 0.05], x]) +
           0.5 (PDF[NormalDistribution[.8, 0.15], x]);

In[•]:= Dsu6 = 0.5 (PDF[NormalDistribution[0.1, 0.03], x]) +
           0.5 (PDF[NormalDistribution[.85, 0.15], x]);
        Dsl6 = 0.5 (PDF[NormalDistribution[0.1, 0.03], x]) +
           0.5 (PDF[NormalDistribution[.85, 0.15], x]);

In[•]:= alignlist = {1, 1, 1, 1, 1, 1};

In[•]:= xrange = 1.6;
```

## a-c

```
In[•]:= Dsu1 = 0.5 (PDF[NormalDistribution[.6, 0.15], x]) +
           0.5 (PDF[NormalDistribution[.6, 0.15], x]);
        Dsl1 = 0.5 (PDF[NormalDistribution[.6, 0.15], x]) +
           0.5 (PDF[NormalDistribution[.6, 0.15], x]);

In[•]:= Dsu2 = 0.5 (PDF[NormalDistribution[0.5, 0.15], x]) +
           0.5 (PDF[NormalDistribution[.65, 0.15], x]);
        Dsl2 = 0.5 (PDF[NormalDistribution[0.5, 0.15], x]) +
           0.5 (PDF[NormalDistribution[.65, 0.15], x]);

In[•]:= Dsu3 = 0.5 (PDF[NormalDistribution[.4 , 0.15], x]) +
           0.5 (PDF[NormalDistribution[.7, 0.15], x]);
        Dsl3 = 0.5 (PDF[NormalDistribution[.4 , 0.15], x]) +
           0.5 (PDF[NormalDistribution[.7, 0.15], x]);

In[•]:= Dsu4 = 0.5 (PDF[NormalDistribution[0.3, 0.15], x]) +
           0.5 (PDF[NormalDistribution[.75, 0.15], x]);
        Dsl4 = 0.5 (PDF[NormalDistribution[0.3, 0.15], x]) +
           0.5 (PDF[NormalDistribution[.75, 0.15], x]);

In[•]:= Dsu5 = 0.5 (PDF[NormalDistribution[0.2, 0.15], x]) +
           0.5 (PDF[NormalDistribution[.8, 0.15], x]);
        Dsl5 = 0.5 (PDF[NormalDistribution[0.2, 0.15], x]) +
           0.5 (PDF[NormalDistribution[.8, 0.15], x]);

In[•]:= Dsu6 = 0.5 (PDF[NormalDistribution[0.1, 0.15], x]) +
           0.5 (PDF[NormalDistribution[.85, 0.15], x]);
        Dsl6 = 0.5 (PDF[NormalDistribution[0.1, 0.15], x]) +
           0.5 (PDF[NormalDistribution[.85, 0.15], x]);

In[•]:= alignlist = {1, 1, 1, 1, 1, 1};

In[•]:= xrange = 1.6;
```

## a-d

```
In[•]:= Dsu1 = 0.5 (PDF[NormalDistribution[.6, 0.15], x]) +
           0.5 (PDF[NormalDistribution[.6, 0.15], x]);
        Dsl1 = 0.5 (PDF[NormalDistribution[.6, 0.15], x]) +
           0.5 (PDF[NormalDistribution[.6, 0.15], x]);

In[•]:= Dsu2 = 0.5 (PDF[NormalDistribution[0.5, 0.15], x]) +
           0.5 (PDF[NormalDistribution[.7, 0.15], x]);
        Dsl2 = 0.5 (PDF[NormalDistribution[0.5, 0.15], x]) +
           0.5 (PDF[NormalDistribution[.7, 0.15], x]);
```

```
In[•]:= Dsu3 = 0.5 (PDF[NormalDistribution[.4 , 0.15], x]) +
            0.5 (PDF[NormalDistribution[.8, 0.15], x]);
        Dsl3 = 0.5 (PDF[NormalDistribution[.4 , 0.15], x]) +
            0.5 (PDF[NormalDistribution[.8, 0.15], x]);

In[•]:= Dsu4 = 0.5 (PDF[NormalDistribution[0.3, 0.1], x]) +
            0.5 (PDF[NormalDistribution[.9, 0.15], x]);
        Dsl4 = 0.5 (PDF[NormalDistribution[0.3, 0.1], x]) +
            0.5 (PDF[NormalDistribution[.9, 0.15], x]);

In[•]:= Dsu5 = 0.5 (PDF[NormalDistribution[0.2, 0.05], x]) +
            0.5 (PDF[NormalDistribution[1, 0.2], x]);
        Dsl5 = 0.5 (PDF[NormalDistribution[0.2, 0.05], x]) +
            0.5 (PDF[NormalDistribution[1, 0.2], x]);

In[•]:= Dsu6 = 0.5 (PDF[NormalDistribution[0.1, 0.03], x]) +
            0.5 (PDF[NormalDistribution[1.1, 0.2], x]);
        Dsl6 = 0.5 (PDF[NormalDistribution[0.1, 0.03], x]) +
            0.5 (PDF[NormalDistribution[1.1, 0.2], x]);

In[•]:= alignlist = {1, 1, 1, 1, 1, 1};

In[•]:= xrange = 1.6;
```

## a-e

```
In[•]:= Dsu1 = 0.5 (PDF[NormalDistribution[.6, 0.15], x]) +
            0.5 (PDF[NormalDistribution[.6, 0.15], x]);
        Dsl1 = 0.5 (PDF[NormalDistribution[.6, 0.15], x]) +
            0.5 (PDF[NormalDistribution[.6, 0.15], x]);

In[•]:= Dsu2 = 0.5 (PDF[NormalDistribution[0.5, 0.15], x]) +
            0.5 (PDF[NormalDistribution[.7, 0.15], x]);
        Dsl2 = 0.5 (PDF[NormalDistribution[0.5, 0.15], x]) +
            0.5 (PDF[NormalDistribution[.7, 0.15], x]);

In[•]:= Dsu3 = 0.5 (PDF[NormalDistribution[.4 , 0.15], x]) +
            0.5 (PDF[NormalDistribution[.8, 0.15], x]);
        Dsl3 = 0.5 (PDF[NormalDistribution[.4 , 0.15], x]) +
            0.5 (PDF[NormalDistribution[.8, 0.15], x]);

In[•]:= Dsu4 = 0.5 (PDF[NormalDistribution[0.3, 0.15], x]) +
            0.5 (PDF[NormalDistribution[.9, 0.15], x]);
        Dsl4 = 0.5 (PDF[NormalDistribution[0.3, 0.15], x]) +
            0.5 (PDF[NormalDistribution[.9, 0.15], x]);
```

```
In[•]:= Dsu5 = 0.5 (PDF[NormalDistribution[0.2, 0.15], x]) +
            0.5 (PDF[NormalDistribution[1, 0.2], x]);
        Dsl5 = 0.5 (PDF[NormalDistribution[0.2, 0.15], x]) +
            0.5 (PDF[NormalDistribution[1, 0.2], x]);

In[•]:= Dsu6 = 0.5 (PDF[NormalDistribution[0.1, 0.15], x]) +
            0.5 (PDF[NormalDistribution[1.1, 0.2], x]);
        Dsl6 = 0.5 (PDF[NormalDistribution[0.1, 0.15], x]) +
            0.5 (PDF[NormalDistribution[1.1, 0.2], x]);

In[•]:= alignlist = {1, 1, 1, 1, 1, 1};

In[•]:= xrange = 1.6;
```

## a-f

```
In[•]:= Dsu1 = 0.5 (PDF[NormalDistribution[.6, 0.15], x]) +
            0.5 (PDF[NormalDistribution[.6, 0.15], x]);
        Dsl1 = 0.5 (PDF[NormalDistribution[.6, 0.15], x]) +
            0.5 (PDF[NormalDistribution[.6, 0.15], x]);

In[•]:= Dsu2 = 0.5 (PDF[NormalDistribution[0.55, 0.15], x]) +
            0.5 (PDF[NormalDistribution[.7, 0.15], x]);
        Dsl2 = 0.5 (PDF[NormalDistribution[0.55, 0.15], x]) +
            0.5 (PDF[NormalDistribution[.7, 0.15], x]);

In[•]:= Dsu3 = 0.5 (PDF[NormalDistribution[.5 , 0.15], x]) +
            0.5 (PDF[NormalDistribution[.8, 0.15], x]);
        Dsl3 = 0.5 (PDF[NormalDistribution[.5 , 0.15], x]) +
            0.5 (PDF[NormalDistribution[.8, 0.15], x]);

In[•]:= Dsu4 = 0.5 (PDF[NormalDistribution[0.45, 0.15], x]) +
            0.5 (PDF[NormalDistribution[.9, 0.15], x]);
        Dsl4 = 0.5 (PDF[NormalDistribution[0.45, 0.15], x]) +
            0.5 (PDF[NormalDistribution[.9, 0.15], x]);

In[•]:= Dsu5 = 0.5 (PDF[NormalDistribution[0.4, 0.15], x]) +
            0.5 (PDF[NormalDistribution[1, 0.2], x]);
        Dsl5 = 0.5 (PDF[NormalDistribution[0.4, 0.15], x]) +
            0.5 (PDF[NormalDistribution[1, 0.2], x]);

In[•]:= Dsu6 = 0.5 (PDF[NormalDistribution[0.35, 0.1], x]) +
            0.5 (PDF[NormalDistribution[1.1, 0.2], x]);
        Dsl6 = 0.5 (PDF[NormalDistribution[0.35, 0.1], x]) +
            0.5 (PDF[NormalDistribution[1.1, 0.2], x]);

In[•]:= alignlist = {1, 1, 1, 1, 1, 1};
```

```
In[•]:= xrange = 1.6;
```

### Figure 5 Hypostomatous normal unimodal to skewed

## a-b

```
In[•]:= Dsu1 = 0 (PDF[NormalDistribution[.3, 0.1], x]) +
            0 (PDF[NormalDistribution[.45, 0.15], x]) +
            1 (PDF[NormalDistribution[.6, 0.2], x]);
        Dsl1 = 0 (PDF[NormalDistribution[.3, 0.1], x]) +
            0 (PDF[NormalDistribution[.45, 0.15], x]) +
            1 (PDF[NormalDistribution[.6, 0.2], x]);
```

```
In[•]:= Dsu2 = 0.1 (PDF[NormalDistribution[.3, 0.1], x]) +
            0.2 (PDF[NormalDistribution[.45, 0.15], x]) +
            0.7 (PDF[NormalDistribution[.6, 0.2], x]);
        Dsl2 = 0.1 (PDF[NormalDistribution[.3, 0.1], x]) +
            0.2 (PDF[NormalDistribution[.45, 0.15], x]) +
            0.7 (PDF[NormalDistribution[.6, 0.2], x]);
```

```
In[•]:= Dsu3 = 0.2 (PDF[NormalDistribution[.3, 0.1], x]) +
            0.2 (PDF[NormalDistribution[.45, 0.15], x]) +
            0.6 (PDF[NormalDistribution[.6, 0.2], x]);
        Dsl3 = 0.2 (PDF[NormalDistribution[.3, 0.1], x]) +
            0.2 (PDF[NormalDistribution[.45, 0.15], x]) +
            0.6 (PDF[NormalDistribution[.6, 0.2], x]);
```

```
In[•]:= Dsu4 = 0.3 (PDF[NormalDistribution[.3, 0.1], x]) +
            0.3 (PDF[NormalDistribution[.45, 0.15], x]) +
            0.4 (PDF[NormalDistribution[.6, 0.2], x]);
        Dsl4 = 0.3 (PDF[NormalDistribution[.3, 0.1], x]) +
            0.3 (PDF[NormalDistribution[.45, 0.15], x]) +
            0.4 (PDF[NormalDistribution[.6, 0.2], x]);
```

```
In[•]:= Dsu5 = 0.4 (PDF[NormalDistribution[.25, 0.08], x]) +
            0.3 (PDF[NormalDistribution[.4, 0.125], x]) +
            0.3 (PDF[NormalDistribution[.6, 0.2], x]);
        Dsl5 = 0.4 (PDF[NormalDistribution[.25, 0.08], x]) +
            0.3 (PDF[NormalDistribution[.4, 0.125], x]) +
            0.3 (PDF[NormalDistribution[.6, 0.2], x]);
```

```
In[•]:= Dsu6 = 0.5 (PDF[NormalDistribution[.2, 0.07], x]) +
           0.4 (PDF[NormalDistribution[.36, 0.12], x]) +
           0.1 (PDF[NormalDistribution[.6, 0.2], x]);
        Dsl6 = 0.5 (PDF[NormalDistribution[.2, 0.07], x]) +
           0.4 (PDF[NormalDistribution[.36, 0.12], x]) +
           0.1 (PDF[NormalDistribution[.6, 0.2], x]);

In[•]:= alignlist = {1, 1, 1, 1, 1, 1};

In[•]:= xrange = 3;
```

## a-c

```
In[•]:= Dsu1 = 0.5 (PDF[NormalDistribution[.6, 0.2], x]) +
           0.5 (PDF[NormalDistribution[.6, 0.2], x]);
        Dsl1 = 0.5 (PDF[NormalDistribution[.6, 0.2], x]) +
           0.5 (PDF[NormalDistribution[.6, 0.2], x]);

In[•]:= Dsu2 = 0.45 (PDF[NormalDistribution[.6, 0.2], x]) +
           0.55 (PDF[NormalDistribution[.5, 0.3], x]);
        Dsl2 = 0.45 (PDF[NormalDistribution[.6, 0.2], x]) +
           0.55 (PDF[NormalDistribution[.5, 0.3], x]);

In[•]:= Dsu3 = 0.4 (PDF[NormalDistribution[.5, 0.2], x]) +
           0.6 (PDF[NormalDistribution[.4, 0.4], x]);
        Dsl3 = 0.4 (PDF[NormalDistribution[.5, 0.2], x]) +
           0.6 (PDF[NormalDistribution[.4, 0.4], x]);

In[•]:= Dsu4 = 0.3 (PDF[NormalDistribution[.4, 0.2], x]) +
           0.7 (PDF[NormalDistribution[.3, 0.5], x]);
        Dsl4 = 0.3 (PDF[NormalDistribution[.4, 0.2], x]) +
           0.7 (PDF[NormalDistribution[.3, 0.5], x]);

In[•]:= Dsu5 = 0.2 (PDF[NormalDistribution[.3, 0.2], x]) +
           0.8 (PDF[NormalDistribution[.2, 0.6], x]);
        Dsl5 = 0.2 (PDF[NormalDistribution[.3, 0.2], x]) +
           0.8 (PDF[NormalDistribution[.2, 0.6], x]);

In[•]:= Dsu6 = 0.1 (PDF[NormalDistribution[.2, 0.2], x]) +
           0.9 (PDF[NormalDistribution[.1, 0.7], x]);
        Dsl6 = 0.1 (PDF[NormalDistribution[.2, 0.2], x]) +
           0.9 (PDF[NormalDistribution[.1, 0.7], x]);

In[•]:= alignlist = {1, 1, 1, 1, 1, 1};

In[•]:= xrange = 3;
```

## a-d

```
In[•]:= Dsu1 = 1 (PDF[NormalDistribution[.6, 0.2], x]) +
    0 (PDF[NormalDistribution[.15, 0.05], x]) +
    0 (PDF[NormalDistribution[.2, 0.07], x]) +
    0 (PDF[NormalDistribution[.3, 0.1], x]) +
    0 (PDF[NormalDistribution[.4, 0.13], x]) +
    0 (PDF[NormalDistribution[.5, 0.15], x]) +
    0 (PDF[NormalDistribution[.7, 0.23], x]) +
    0 (PDF[NormalDistribution[.8, 0.25], x]) +
    0 (PDF[NormalDistribution[.9, 0.3], x]);
Dsl1 = 1 (PDF[NormalDistribution[.6, 0.2], x]) +
    0 (PDF[NormalDistribution[.15, 0.05], x]) +
    0 (PDF[NormalDistribution[.2, 0.07], x]) +
    0 (PDF[NormalDistribution[.3, 0.1], x]) +
    0 (PDF[NormalDistribution[.4, 0.13], x]) +
    0 (PDF[NormalDistribution[.5, 0.15], x]) +
    0 (PDF[NormalDistribution[.7, 0.23], x]) +
    0 (PDF[NormalDistribution[.8, 0.25], x]) +
    0 (PDF[NormalDistribution[.9, 0.3], x]);
```

```
In[•]:= Dsu2 = .7 (PDF[NormalDistribution[.6, 0.2], x]) +
    0.02 (PDF[NormalDistribution[.15, 0.05], x]) +
    0.02 (PDF[NormalDistribution[.2, 0.07], x]) +
    0 (PDF[NormalDistribution[.3, 0.1], x]) +
    0.05 (PDF[NormalDistribution[.4, 0.13], x]) +
    .05 (PDF[NormalDistribution[.5, 0.15], x]) +
    .1 (PDF[NormalDistribution[.8, 0.23], x]) +
    0.025 (PDF[NormalDistribution[1, 0.25], x]) +
    0 (PDF[NormalDistribution[1.2, 0.3], x]);
Dsl2 = .7 (PDF[NormalDistribution[.6, 0.2], x]) +
    0.025 (PDF[NormalDistribution[.15, 0.05], x]) +
    0.025 (PDF[NormalDistribution[.2, 0.07], x]) +
    0 (PDF[NormalDistribution[.3, 0.1], x]) +
    0.05 (PDF[NormalDistribution[.4, 0.13], x]) +
    .05 (PDF[NormalDistribution[.5, 0.15], x]) +
    .1 (PDF[NormalDistribution[.8, 0.23], x]) +
    0.025 (PDF[NormalDistribution[1, 0.25], x]) +
    0 (PDF[NormalDistribution[1.2, 0.3], x]);
```

```
In[•]:= Dsu3 = 0.5 (PDF[NormalDistribution[.6, 0.2], x]) +
    .05 (PDF[NormalDistribution[.15, 0.05], x]) +
    .05 (PDF[NormalDistribution[.2, 0.07], x]) +
    .1 (PDF[NormalDistribution[.3, 0.1], x]) +
    0.1 (PDF[NormalDistribution[.4, 0.13], x]) +
    0.0 (PDF[NormalDistribution[.5, 0.15], x]) +
    0.1 (PDF[NormalDistribution[.8, 0.23], x]) +
    0.00 (PDF[NormalDistribution[1, 0.3], x]) +
    0.075 (PDF[NormalDistribution[1.2, 0.4], x]) +
    0.025 (PDF[NormalDistribution[1.5, 0.5], x]);
Dsl3 = 0.5 (PDF[NormalDistribution[.6, 0.2], x]) +
    .05 (PDF[NormalDistribution[.15, 0.05], x]) +
    .05 (PDF[NormalDistribution[.2, 0.07], x]) +
    .1 (PDF[NormalDistribution[.3, 0.1], x]) +
    0.1 (PDF[NormalDistribution[.4, 0.13], x]) +
    0.0 (PDF[NormalDistribution[.5, 0.15], x]) +
    0.1 (PDF[NormalDistribution[.8, 0.23], x]) +
    0.00 (PDF[NormalDistribution[1, 0.3], x]) +
    0.075 (PDF[NormalDistribution[1.2, 0.4], x]) +
    0.025 (PDF[NormalDistribution[1.5, 0.5], x]);
```

```
In[•]:= Dsu4 = 0.4 (PDF[NormalDistribution[.6, 0.2], x]) +
    .1 (PDF[NormalDistribution[.15, 0.05], x]) +
    .1 (PDF[NormalDistribution[.2, 0.07], x]) +
    .1 (PDF[NormalDistribution[.3, 0.1], x]) +
    0.1 (PDF[NormalDistribution[.4, 0.13], x]) +
    0.0 (PDF[NormalDistribution[.5, 0.15], x]) +
    0.1 (PDF[NormalDistribution[.8, 0.23], x]) +
    0.00 (PDF[NormalDistribution[1, 0.3], x]) +
    0.1 (PDF[NormalDistribution[1.2, 0.4], x]) +
    0.05 (PDF[NormalDistribution[1.5, 0.5], x]);
Dsl4 = 0.4 (PDF[NormalDistribution[.6, 0.2], x]) +
    .1 (PDF[NormalDistribution[.15, 0.05], x]) +
    .1 (PDF[NormalDistribution[.2, 0.07], x]) +
    .1 (PDF[NormalDistribution[.3, 0.1], x]) +
    0.1 (PDF[NormalDistribution[.4, 0.13], x]) +
    0.0 (PDF[NormalDistribution[.5, 0.15], x]) +
    0.1 (PDF[NormalDistribution[.8, 0.23], x]) +
    0.00 (PDF[NormalDistribution[1, 0.3], x]) +
    0.1 (PDF[NormalDistribution[1.2, 0.4], x]) +
    0.05 (PDF[NormalDistribution[1.5, 0.5], x]);
```

```
In[•]:= Dsu5 = 0.2 (PDF[NormalDistribution[.6, 0.2], x]) +
    .1 (PDF[NormalDistribution[.15, 0.05], x]) +
    .1 (PDF[NormalDistribution[.2, 0.07], x]) +
    .1 (PDF[NormalDistribution[.3, 0.1], x]) +
    0.1 (PDF[NormalDistribution[.4, 0.13], x]) +
    0.0 (PDF[NormalDistribution[.5, 0.15], x]) +
    0.1 (PDF[NormalDistribution[.8, 0.23], x]) +
    0.00 (PDF[NormalDistribution[1, 0.3], x]) +
    0.1 (PDF[NormalDistribution[1.2, 0.4], x]) +
    0.05 (PDF[NormalDistribution[1.5, 0.5], x]);
Dsl5 = 0.2 (PDF[NormalDistribution[.6, 0.2], x]) +
    .1 (PDF[NormalDistribution[.15, 0.05], x]) +
    .1 (PDF[NormalDistribution[.2, 0.07], x]) +
    .1 (PDF[NormalDistribution[.3, 0.1], x]) +
    0.1 (PDF[NormalDistribution[.4, 0.13], x]) +
    0.0 (PDF[NormalDistribution[.5, 0.15], x]) +
    0.1 (PDF[NormalDistribution[.8, 0.23], x]) +
    0.00 (PDF[NormalDistribution[1, 0.3], x]) +
    0.1 (PDF[NormalDistribution[1.2, 0.4], x]) +
    0.05 (PDF[NormalDistribution[1.5, 0.5], x]);
```

```
In[•]:= Dsu6 = 0.1 (PDF[NormalDistribution[.6, 0.2], x]) +
    .1 (PDF[NormalDistribution[.15, 0.05], x]) +
    .1 (PDF[NormalDistribution[.2, 0.07], x]) +
    .1 (PDF[NormalDistribution[.3, 0.1], x]) +
    0.1 (PDF[NormalDistribution[.4, 0.13], x]) +
    0.0 (PDF[NormalDistribution[.5, 0.15], x]) +
    0.1 (PDF[NormalDistribution[.8, 0.23], x]) +
    0.00 (PDF[NormalDistribution[1, 0.3], x]) +
    0.1 (PDF[NormalDistribution[1.2, 0.4], x]) +
    0.05 (PDF[NormalDistribution[1.5, 0.5], x]);
Dsl6 = 0.1 (PDF[NormalDistribution[.6, 0.2], x]) +
    .1 (PDF[NormalDistribution[.15, 0.05], x]) +
    .1 (PDF[NormalDistribution[.2, 0.07], x]) +
    .1 (PDF[NormalDistribution[.3, 0.1], x]) +
    0.1 (PDF[NormalDistribution[.4, 0.13], x]) +
    0.0 (PDF[NormalDistribution[.5, 0.15], x]) +
    0.1 (PDF[NormalDistribution[.8, 0.23], x]) +
    0.00 (PDF[NormalDistribution[1, 0.3], x]) +
    0.1 (PDF[NormalDistribution[1.2, 0.4], x]) +
    0.05 (PDF[NormalDistribution[1.5, 0.5], x]);
```

```
In[•]:= alignlist = {1, 1, 1, 1, 1, 1};
```

```
In[•]:= xrange = 3;
```

## a-e

```
In[●]:= Dsu1 = 1 (PDF[NormalDistribution[.6, 0.2], x]) +
            0 (PDF[NormalDistribution[.15, 0.05], x]) +
            0 (PDF[NormalDistribution[.2, 0.07], x]) +
            0 (PDF[NormalDistribution[.3, 0.1], x]) +
            0 (PDF[NormalDistribution[.4, 0.13], x]) +
            0 (PDF[NormalDistribution[.5, 0.15], x]) +
            0 (PDF[NormalDistribution[.7, 0.23], x]) +
            0 (PDF[NormalDistribution[.8, 0.1], x]) +
            0 (PDF[NormalDistribution[.9, 0.3], x]);
        Dsl1 = 1 (PDF[NormalDistribution[.6, 0.2], x]) +
            0 (PDF[NormalDistribution[.15, 0.05], x]) +
            0 (PDF[NormalDistribution[.2, 0.07], x]) +
            0 (PDF[NormalDistribution[.3, 0.1], x]) +
            0 (PDF[NormalDistribution[.4, 0.13], x]) +
            0 (PDF[NormalDistribution[.5, 0.15], x]) +
            0 (PDF[NormalDistribution[.7, 0.23], x]) +
            0 (PDF[NormalDistribution[.8, 0.1], x]) + 0 (PDF[NormalDistribution[.9, 0.3], x]);
```

```
In[●]:= Dsu2 = .7 (PDF[NormalDistribution[.6, 0.2], x]) +
            0.0 (PDF[NormalDistribution[.15, 0.05], x]) +
            0.0 (PDF[NormalDistribution[.2, 0.07], x]) +
            0. (PDF[NormalDistribution[.3, 0.1], x]) +
            0. (PDF[NormalDistribution[.4, 0.13], x]) +
            .1 (PDF[NormalDistribution[.5, 0.15], x]) +
            .15 (PDF[NormalDistribution[.8, 0.2], x]) +
            0.0 (PDF[NormalDistribution[1, 0.25], x]) +
            0.0 (PDF[NormalDistribution[1.2, 0.3], x]);
        Dsl2 = .7 (PDF[NormalDistribution[.6, 0.2], x]) +
            0.0 (PDF[NormalDistribution[.15, 0.05], x]) +
            0.0 (PDF[NormalDistribution[.2, 0.07], x]) +
            0. (PDF[NormalDistribution[.3, 0.1], x]) +
            0. (PDF[NormalDistribution[.4, 0.13], x]) +
            .1 (PDF[NormalDistribution[.5, 0.15], x]) +
            .15 (PDF[NormalDistribution[.8, 0.2 ], x]) +
            0.0 (PDF[NormalDistribution[1, 0.25], x]) +
            0.0 (PDF[NormalDistribution[1.2, 0.3], x]);
```

```
In[•]:= Dsu3 = 0.3 (PDF[NormalDistribution[.6, 0.2], x]) +
            .0 (PDF[NormalDistribution[.15, 0.05], x]) +
            .0 (PDF[NormalDistribution[.2, 0.07], x]) +
            .1 (PDF[NormalDistribution[.3, 0.2], x]) +
            0.1 (PDF[NormalDistribution[.4, 0.2], x]) +
            0.1 (PDF[NormalDistribution[.5, 0.15], x]) +
            0.5 (PDF[NormalDistribution[.8, 0.2], x]) +
            0.0 (PDF[NormalDistribution[1, 0.1], x]) +
            0.00 (PDF[NormalDistribution[1.2, 0.4], x]) +
            0.00 (PDF[NormalDistribution[1.5, 0.5], x]);
        Dsl3 = 0.3 (PDF[NormalDistribution[.6, 0.2], x]) +
            .0 (PDF[NormalDistribution[.15, 0.05], x]) +
            .0 (PDF[NormalDistribution[.2, 0.07], x]) +
            .1 (PDF[NormalDistribution[.3, 0.2], x]) +
            0.1 (PDF[NormalDistribution[.4, 0.2], x]) +
            0.1 (PDF[NormalDistribution[.5, 0.15], x]) +
            0.5 (PDF[NormalDistribution[.8, 0.2], x]) +
            0.0 (PDF[NormalDistribution[1, 0.1], x]) +
            0.00 (PDF[NormalDistribution[1.2, 0.4], x]) +
            0.00 (PDF[NormalDistribution[1.5, 0.5], x]);
```

```
In[•]:= Dsu4 = 0.1 (PDF[NormalDistribution[.6, 0.3], x]) +
            .0 (PDF[NormalDistribution[.15, 0.05], x]) +
            0. (PDF[NormalDistribution[.2, 0.07], x]) +
            .1 (PDF[NormalDistribution[.3, 0.15], x]) +
            0.1 (PDF[NormalDistribution[.4, 0.2], x]) +
            0.1 (PDF[NormalDistribution[.5, 0.2], x]) +
            0.3 (PDF[NormalDistribution[.8, 0.2], x]) +
            0.2 (PDF[NormalDistribution[1, 0.1], x]) +
            0. (PDF[NormalDistribution[1.2, 0.4], x]) +
            0.0 (PDF[NormalDistribution[1.5, 0.5], x]);
        Dsl4 = 0.1 (PDF[NormalDistribution[.6, 0.3], x]) +
            .0 (PDF[NormalDistribution[.15, 0.05], x]) +
            0. (PDF[NormalDistribution[.2, 0.07], x]) +
            .1 (PDF[NormalDistribution[.3, 0.15], x]) +
            0.1 (PDF[NormalDistribution[.4, 0.2], x]) +
            0.1 (PDF[NormalDistribution[.5, 0.2], x]) +
            0.3 (PDF[NormalDistribution[.8, 0.2], x]) +
            0.2 (PDF[NormalDistribution[1, 0.1], x]) +
            0. (PDF[NormalDistribution[1.2, 0.4], x]) +
            0.0 (PDF[NormalDistribution[1.5, 0.5], x]);
```

```
In[•]:= Dsu5 = 0.1 (PDF[NormalDistribution[.6, 0.3], x]) +
            .0 (PDF[NormalDistribution[.15, 0.05], x]) +
            .1 (PDF[NormalDistribution[.2, 0.4], x]) +
            .1 (PDF[NormalDistribution[.3, 0.3], x]) +
            0.1 (PDF[NormalDistribution[.4, 0.25], x]) +
            0.1 (PDF[NormalDistribution[.5, 0.3], x]) +
            0.1 (PDF[NormalDistribution[.8, 0.2], x]) +
            0.1 (PDF[NormalDistribution[.9, 0.2], x]) +
            0.1 (PDF[NormalDistribution[1, 0.2], x]) +
            0.3 (PDF[NormalDistribution[1.1, 0.1], x]);
        Dsl5 = 0.1 (PDF[NormalDistribution[.6, 0.3], x]) +
            .0 (PDF[NormalDistribution[.15, 0.05], x]) +
            .1 (PDF[NormalDistribution[.2, 0.4], x]) +
            .1 (PDF[NormalDistribution[.3, 0.3], x]) +
            0.1 (PDF[NormalDistribution[.4, 0.25], x]) +
            0.1 (PDF[NormalDistribution[.5, 0.3], x]) +
            0.1 (PDF[NormalDistribution[.8, 0.2], x]) +
            0.1 (PDF[NormalDistribution[.9, 0.2], x]) +
            0.1 (PDF[NormalDistribution[1, 0.2], x]) +
            0.3 (PDF[NormalDistribution[1.1, 0.1], x]);
```

```
In[•]:= Dsu6 = 0.1 (PDF[NormalDistribution[.6, 0.3], x]) +
            .2 (PDF[NormalDistribution[.1, 0.3], x]) +
            .1 (PDF[NormalDistribution[.2, 0.4], x]) +
            .05 (PDF[NormalDistribution[.3, 0.3], x]) +
            0.05 (PDF[NormalDistribution[.4, 0.25], x]) +
            0.05 (PDF[NormalDistribution[.5, 0.3], x]) +
            0.05 (PDF[NormalDistribution[.8, 0.2], x]) +
            0.05 (PDF[NormalDistribution[.9, 0.2], x]) +
            0.2 (PDF[NormalDistribution[1., 0.2], x]) +
            0.45 (PDF[NormalDistribution[1.25, 0.1], x]);
        Dsl6 = 0.1 (PDF[NormalDistribution[.6, 0.3], x]) +
            .2 (PDF[NormalDistribution[.1, 0.3], x]) +
            .1 (PDF[NormalDistribution[.2, 0.4], x]) +
            .05 (PDF[NormalDistribution[.3, 0.3], x]) +
            0.05 (PDF[NormalDistribution[.4, 0.25], x]) +
            0.05 (PDF[NormalDistribution[.5, 0.3], x]) +
            0.05 (PDF[NormalDistribution[.8, 0.2], x]) +
            0.05 (PDF[NormalDistribution[.9, 0.2], x]) +
            0.2 (PDF[NormalDistribution[1., 0.2], x]) +
            0.45 (PDF[NormalDistribution[1.25, 0.1], x]);
```

```
In[•]:= alignlist = {1, 1, 1, 1, 1, 1};
```

```
In[•]:= xrange = 3;
```

## a-f

In[•]:=

```
Dsu1 = 1 (PDF[NormalDistribution[.6, 0.2], x]) +
    0 (PDF[NormalDistribution[.15, 0.05], x]) +
    0 (PDF[NormalDistribution[.2, 0.07], x]) +
    0 (PDF[NormalDistribution[.3, 0.1], x]) +
    0 (PDF[NormalDistribution[.4, 0.13], x]) +
    0 (PDF[NormalDistribution[.5, 0.15], x]) +
    0 (PDF[NormalDistribution[.7, 0.23], x]) +
    0 (PDF[NormalDistribution[.8, 0.1], x]) +
    0 (PDF[NormalDistribution[.9, 0.3], x]);
Dsl1 = 1 (PDF[NormalDistribution[.6, 0.2], x]) +
    0 (PDF[NormalDistribution[.15, 0.05], x]) +
    0 (PDF[NormalDistribution[.2, 0.07], x]) +
    0 (PDF[NormalDistribution[.3, 0.1], x]) +
    0 (PDF[NormalDistribution[.4, 0.13], x]) +
    0 (PDF[NormalDistribution[.5, 0.15], x]) +
    0 (PDF[NormalDistribution[.7, 0.23], x]) +
    0 (PDF[NormalDistribution[.8, 0.1], x]) + 0 (PDF[NormalDistribution[.9, 0.3], x]);
```

In[•]:=

```
Dsu2 = .7 (PDF[NormalDistribution[.6, 0.2], x]) +
    0.01 (PDF[NormalDistribution[.15, 0.1], x]) +
    0.01 (PDF[NormalDistribution[.2, 0.2], x]) +
    0.01 (PDF[NormalDistribution[.3, 0.3], x]) +
    0. (PDF[NormalDistribution[.4, 0.13], x]) +
    .1 (PDF[NormalDistribution[.5, 0.15], x]) +
    .2 (PDF[NormalDistribution[.8, 0.3], x]) +
    0.0 (PDF[NormalDistribution[1, 0.25], x]) +
    0.0 (PDF[NormalDistribution[1.2, 0.3], x]);
Dsl2 = .7 (PDF[NormalDistribution[.6, 0.2], x]) +
    0.01 (PDF[NormalDistribution[.15, 0.1], x]) +
    0.01 (PDF[NormalDistribution[.2, 0.2], x]) +
    0.01 (PDF[NormalDistribution[.3, 0.3], x]) +
    0. (PDF[NormalDistribution[.4, 0.13], x]) +
    .1 (PDF[NormalDistribution[.5, 0.15], x]) +
    .2 (PDF[NormalDistribution[.8, 0.3 ], x]) +
    0.0 (PDF[NormalDistribution[1, 0.25], x]) +
    0.0 (PDF[NormalDistribution[1.2, 0.3], x]);
```

*In[•]:=*

```
Dsu3 = 0.3 (PDF[NormalDistribution[.6, 0.2], x]) +
    .0 (PDF[NormalDistribution[.15, 0.05], x]) +
    .0 (PDF[NormalDistribution[.2, 0.07], x]) +
    .1 (PDF[NormalDistribution[.3, 0.2], x]) +
    0.1 (PDF[NormalDistribution[.4, 0.2], x]) +
    0.1 (PDF[NormalDistribution[.5, 0.15], x]) +
    0.5 (PDF[NormalDistribution[.9, 0.2], x]) +
    0.0 (PDF[NormalDistribution[1, 0.1], x]) +
    0.00 (PDF[NormalDistribution[1.2, 0.4], x]) +
    0.00 (PDF[NormalDistribution[1.5, 0.5], x]);
Dsl3 = 0.3 (PDF[NormalDistribution[.6, 0.2], x]) +
    .0 (PDF[NormalDistribution[.15, 0.05], x]) +
    .0 (PDF[NormalDistribution[.2, 0.07], x]) +
    .1 (PDF[NormalDistribution[.3, 0.2], x]) +
    0.1 (PDF[NormalDistribution[.4, 0.2], x]) +
    0.1 (PDF[NormalDistribution[.5, 0.15], x]) +
    0.5 (PDF[NormalDistribution[.9, 0.2], x]) +
    0.0 (PDF[NormalDistribution[1, 0.1], x]) +
    0.00 (PDF[NormalDistribution[1.2, 0.4], x]) +
    0.00 (PDF[NormalDistribution[1.5, 0.5], x]);
```

*In[•]:=*

```
Dsu4 = 0.1 (PDF[NormalDistribution[.6, 0.2], x]) +
    .0 (PDF[NormalDistribution[.15, 0.05], x]) +
    .0 (PDF[NormalDistribution[.2, 0.07], x]) +
    .1 (PDF[NormalDistribution[.3, 0.2], x]) +
    0.1 (PDF[NormalDistribution[.4, 0.2], x]) +
    0.1 (PDF[NormalDistribution[.5, 0.15], x]) +
    0.3 (PDF[NormalDistribution[.7, 0.2], x]) +
    0.5 (PDF[NormalDistribution[1, 0.25], x]) +
    0.00 (PDF[NormalDistribution[1.2, 0.4], x]) +
    0.00 (PDF[NormalDistribution[1.5, 0.5], x]);
Dsl4 = 0.1 (PDF[NormalDistribution[.6, 0.2], x]) +
    .0 (PDF[NormalDistribution[.15, 0.05], x]) +
    .0 (PDF[NormalDistribution[.2, 0.07], x]) +
    .1 (PDF[NormalDistribution[.3, 0.2], x]) +
    0.1 (PDF[NormalDistribution[.4, 0.2], x]) +
    0.1 (PDF[NormalDistribution[.5, 0.15], x]) +
    0.3 (PDF[NormalDistribution[.7, 0.2], x]) +
    0.5 (PDF[NormalDistribution[1, 0.25], x]) +
    0.00 (PDF[NormalDistribution[1.2, 0.4], x]) +
    0.00 (PDF[NormalDistribution[1.5, 0.5], x]);
```

```
In[•]:= Dsu5 = 0.1 (PDF[NormalDistribution[.6, 0.3], x]) +
    .0 (PDF[NormalDistribution[.15, 0.05], x]) +
    .0 (PDF[NormalDistribution[.2, 0.07], x]) +
    .1 (PDF[NormalDistribution[.3, 0.2], x]) +
    0.1 (PDF[NormalDistribution[.4, 0.3], x]) +
    0.1 (PDF[NormalDistribution[.5, 0.3], x]) +
    0.1 (PDF[NormalDistribution[.8, 0.3], x]) +
    0.3 (PDF[NormalDistribution[1, 0.25], x]) +
    0.50 (PDF[NormalDistribution[1.2, 0.3], x]) +
    0.00 (PDF[NormalDistribution[1.5, 0.5], x]);
Dsl5 = 0.1 (PDF[NormalDistribution[.6, 0.3], x]) +
    .0 (PDF[NormalDistribution[.15, 0.05], x]) +
    .0 (PDF[NormalDistribution[.2, 0.07], x]) +
    .1 (PDF[NormalDistribution[.3, 0.2], x]) +
    0.1 (PDF[NormalDistribution[.4, 0.3], x]) +
    0.1 (PDF[NormalDistribution[.5, 0.3], x]) +
    0.1 (PDF[NormalDistribution[.8, 0.3], x]) +
    0.3 (PDF[NormalDistribution[1, 0.25], x]) +
    0.50 (PDF[NormalDistribution[1.2, 0.3], x]) +
    0.00 (PDF[NormalDistribution[1.5, 0.5], x]);
```

```
In[•]:= Dsu6 = 0.05 (PDF[NormalDistribution[.6, 0.3], x]) +
    .05 (PDF[NormalDistribution[.1, 0.2], x]) +
    .05 (PDF[NormalDistribution[.2, 0.3], x]) +
    .05 (PDF[NormalDistribution[.3, 0.4], x]) +
    0.05 (PDF[NormalDistribution[.4, 0.3], x]) +
    0.05 (PDF[NormalDistribution[.5, 0.3], x]) +
    0.1 (PDF[NormalDistribution[.8, 0.4], x]) +
    0.1 (PDF[NormalDistribution[1, 0.25], x]) +
    0.30 (PDF[NormalDistribution[1.2, 0.3], x]) +
    0.50 (PDF[NormalDistribution[1.5, .4], x]);
Dsl6 = 0.05 (PDF[NormalDistribution[.6, 0.3], x]) +
    .05 (PDF[NormalDistribution[.1, 0.2], x]) +
    .05 (PDF[NormalDistribution[.2, 0.3], x]) +
    .05 (PDF[NormalDistribution[.3, 0.4], x]) +
    0.05 (PDF[NormalDistribution[.4, 0.3], x]) +
    0.05 (PDF[NormalDistribution[.5, 0.3], x]) +
    0.1 (PDF[NormalDistribution[.8, 0.4], x]) +
    0.1 (PDF[NormalDistribution[1, 0.25], x]) +
    0.30 (PDF[NormalDistribution[1.2, 0.3], x]) +
    0.50 (PDF[NormalDistribution[1.5, .4], x]);
```

```
In[•]:= alignlist = {1, 1, 1, 1, 1, 1};
```

```
In[•]:= xrange = 3;
```

### Figure 6 Amphistomatous normal unimodal to skewed

## a-b

```
In[•]:= Dsu1 = 0 (PDF[NormalDistribution[.3, 0.1], x]) +
            0 (PDF[NormalDistribution[.45, 0.15], x]) +
            1 (PDF[NormalDistribution[.6, 0.2], x]);
        Dsl1 = 0 (PDF[NormalDistribution[.3, 0.1], x]) +
            0 (PDF[NormalDistribution[.45, 0.15], x]) +
            1 (PDF[NormalDistribution[.6, 0.2], x]);
```

```
In[•]:= Dsu2 = 0.1 (PDF[NormalDistribution[.3, 0.1], x]) +
            0.2 (PDF[NormalDistribution[.45, 0.15], x]) +
            0.7 (PDF[NormalDistribution[.6, 0.2], x]);
        Dsl2 = 0.1 (PDF[NormalDistribution[.3, 0.1], x]) +
            0.2 (PDF[NormalDistribution[.45, 0.15], x]) +
            0.7 (PDF[NormalDistribution[.6, 0.2], x]);
```

```
In[•]:= Dsu3 = 0.2 (PDF[NormalDistribution[.3, 0.1], x]) +
            0.2 (PDF[NormalDistribution[.45, 0.15], x]) +
            0.6 (PDF[NormalDistribution[.6, 0.2], x]);
        Dsl3 = 0.2 (PDF[NormalDistribution[.3, 0.1], x]) +
            0.2 (PDF[NormalDistribution[.45, 0.15], x]) +
            0.6 (PDF[NormalDistribution[.6, 0.2], x]);
```

```
In[•]:= Dsu4 = 0.3 (PDF[NormalDistribution[.3, 0.1], x]) +
            0.3 (PDF[NormalDistribution[.45, 0.15], x]) +
            0.4 (PDF[NormalDistribution[.6, 0.2], x]);
        Dsl4 = 0.3 (PDF[NormalDistribution[.3, 0.1], x]) +
            0.3 (PDF[NormalDistribution[.45, 0.15], x]) +
            0.4 (PDF[NormalDistribution[.6, 0.2], x]);
```

```
In[•]:= Dsu5 = 0.4 (PDF[NormalDistribution[.25, 0.08], x]) +
            0.3 (PDF[NormalDistribution[.4, 0.125], x]) +
            0.3 (PDF[NormalDistribution[.6, 0.2], x]);
        Dsl5 = 0.4 (PDF[NormalDistribution[.25, 0.08], x]) +
            0.3 (PDF[NormalDistribution[.4, 0.125], x]) +
            0.3 (PDF[NormalDistribution[.6, 0.2], x]);
```

```
In[•]:= Dsu6 = 0.5 (PDF[NormalDistribution[.2, 0.07], x]) +
           0.4 (PDF[NormalDistribution[.36, 0.12], x]) +
           0.1 (PDF[NormalDistribution[.6, 0.2], x]);
        Dsl6 = 0.5 (PDF[NormalDistribution[.2, 0.07], x]) +
           0.4 (PDF[NormalDistribution[.36, 0.12], x]) +
           0.1 (PDF[NormalDistribution[.6, 0.2], x]);

In[•]:= alignlist = {1, 1, 1, 1, 1, 1};

In[•]:= xrange = 3;
```

## a-c

```
In[•]:= Dsu1 = 0.5 (PDF[NormalDistribution[.6, 0.2], x]) +
           0.5 (PDF[NormalDistribution[.6, 0.2], x]);
        Dsl1 = 0.5 (PDF[NormalDistribution[.6, 0.2], x]) +
           0.5 (PDF[NormalDistribution[.6, 0.2], x]);

In[•]:= Dsu2 = 0.45 (PDF[NormalDistribution[.6, 0.2], x]) +
           0.55 (PDF[NormalDistribution[.5, 0.3], x]);
        Dsl2 = 0.45 (PDF[NormalDistribution[.6, 0.2], x]) +
           0.55 (PDF[NormalDistribution[.5, 0.3], x]);

In[•]:= Dsu3 = 0.4 (PDF[NormalDistribution[.5, 0.2], x]) +
           0.6 (PDF[NormalDistribution[.4, 0.4], x]);
        Dsl3 = 0.4 (PDF[NormalDistribution[.5, 0.2], x]) +
           0.6 (PDF[NormalDistribution[.4, 0.4], x]);

In[•]:= Dsu4 = 0.3 (PDF[NormalDistribution[.4, 0.2], x]) +
           0.7 (PDF[NormalDistribution[.3, 0.5], x]);
        Dsl4 = 0.3 (PDF[NormalDistribution[.4, 0.2], x]) +
           0.7 (PDF[NormalDistribution[.3, 0.5], x]);

In[•]:= Dsu5 = 0.2 (PDF[NormalDistribution[.3, 0.2], x]) +
           0.8 (PDF[NormalDistribution[.2, 0.6], x]);
        Dsl5 = 0.2 (PDF[NormalDistribution[.3, 0.2], x]) +
           0.8 (PDF[NormalDistribution[.2, 0.6], x]);

In[•]:= Dsu6 = 0.1 (PDF[NormalDistribution[.2, 0.2], x]) +
           0.9 (PDF[NormalDistribution[.1, 0.7], x]);
        Dsl6 = 0.1 (PDF[NormalDistribution[.2, 0.2], x]) +
           0.9 (PDF[NormalDistribution[.1, 0.7], x]);

In[•]:= alignlist = {1, 1, 1, 1, 1, 1};

In[•]:= xrange = 3;
```

## a-d

```
In[•]:= Dsu1 = 1 (PDF[NormalDistribution[.6, 0.2], x]) +
    0 (PDF[NormalDistribution[.15, 0.05], x]) +
    0 (PDF[NormalDistribution[.2, 0.07], x]) +
    0 (PDF[NormalDistribution[.3, 0.1], x]) +
    0 (PDF[NormalDistribution[.4, 0.13], x]) +
    0 (PDF[NormalDistribution[.5, 0.15], x]) +
    0 (PDF[NormalDistribution[.7, 0.23], x]) +
    0 (PDF[NormalDistribution[.8, 0.25], x]) +
    0 (PDF[NormalDistribution[.9, 0.3], x]);
Dsl1 = 1 (PDF[NormalDistribution[.6, 0.2], x]) +
    0 (PDF[NormalDistribution[.15, 0.05], x]) +
    0 (PDF[NormalDistribution[.2, 0.07], x]) +
    0 (PDF[NormalDistribution[.3, 0.1], x]) +
    0 (PDF[NormalDistribution[.4, 0.13], x]) +
    0 (PDF[NormalDistribution[.5, 0.15], x]) +
    0 (PDF[NormalDistribution[.7, 0.23], x]) +
    0 (PDF[NormalDistribution[.8, 0.25], x]) +
    0 (PDF[NormalDistribution[.9, 0.3], x]);
```

```
In[•]:= Dsu2 = .7 (PDF[NormalDistribution[.6, 0.2], x]) +
    0.02 (PDF[NormalDistribution[.15, 0.05], x]) +
    0.02 (PDF[NormalDistribution[.2, 0.07], x]) +
    0 (PDF[NormalDistribution[.3, 0.1], x]) +
    0.05 (PDF[NormalDistribution[.4, 0.13], x]) +
    .05 (PDF[NormalDistribution[.5, 0.15], x]) +
    .1 (PDF[NormalDistribution[.8, 0.23], x]) +
    0.025 (PDF[NormalDistribution[1, 0.25], x]) +
    0 (PDF[NormalDistribution[1.2, 0.3], x]);
Dsl2 = .7 (PDF[NormalDistribution[.6, 0.2], x]) +
    0.025 (PDF[NormalDistribution[.15, 0.05], x]) +
    0.025 (PDF[NormalDistribution[.2, 0.07], x]) +
    0 (PDF[NormalDistribution[.3, 0.1], x]) +
    0.05 (PDF[NormalDistribution[.4, 0.13], x]) +
    .05 (PDF[NormalDistribution[.5, 0.15], x]) +
    .1 (PDF[NormalDistribution[.8, 0.23], x]) +
    0.025 (PDF[NormalDistribution[1, 0.25], x]) +
    0 (PDF[NormalDistribution[1.2, 0.3], x]);
```

```
In[•]:= Dsu3 = 0.5 (PDF[NormalDistribution[.6, 0.2], x]) +
    .05 (PDF[NormalDistribution[.15, 0.05], x]) +
    .05 (PDF[NormalDistribution[.2, 0.07], x]) +
    .1 (PDF[NormalDistribution[.3, 0.1], x]) +
    0.1 (PDF[NormalDistribution[.4, 0.13], x]) +
    0.0 (PDF[NormalDistribution[.5, 0.15], x]) +
    0.1 (PDF[NormalDistribution[.8, 0.23], x]) +
    0.00 (PDF[NormalDistribution[1, 0.3], x]) +
    0.075 (PDF[NormalDistribution[1.2, 0.4], x]) +
    0.025 (PDF[NormalDistribution[1.5, 0.5], x]);
Dsl3 = 0.5 (PDF[NormalDistribution[.6, 0.2], x]) +
    .05 (PDF[NormalDistribution[.15, 0.05], x]) +
    .05 (PDF[NormalDistribution[.2, 0.07], x]) +
    .1 (PDF[NormalDistribution[.3, 0.1], x]) +
    0.1 (PDF[NormalDistribution[.4, 0.13], x]) +
    0.0 (PDF[NormalDistribution[.5, 0.15], x]) +
    0.1 (PDF[NormalDistribution[.8, 0.23], x]) +
    0.00 (PDF[NormalDistribution[1, 0.3], x]) +
    0.075 (PDF[NormalDistribution[1.2, 0.4], x]) +
    0.025 (PDF[NormalDistribution[1.5, 0.5], x]);
```

```
In[•]:= Dsu4 = 0.4 (PDF[NormalDistribution[.6, 0.2], x]) +
    .1 (PDF[NormalDistribution[.15, 0.05], x]) +
    .1 (PDF[NormalDistribution[.2, 0.07], x]) +
    .1 (PDF[NormalDistribution[.3, 0.1], x]) +
    0.1 (PDF[NormalDistribution[.4, 0.13], x]) +
    0.0 (PDF[NormalDistribution[.5, 0.15], x]) +
    0.1 (PDF[NormalDistribution[.8, 0.23], x]) +
    0.00 (PDF[NormalDistribution[1, 0.3], x]) +
    0.1 (PDF[NormalDistribution[1.2, 0.4], x]) +
    0.05 (PDF[NormalDistribution[1.5, 0.5], x]);
Dsl4 = 0.4 (PDF[NormalDistribution[.6, 0.2], x]) +
    .1 (PDF[NormalDistribution[.15, 0.05], x]) +
    .1 (PDF[NormalDistribution[.2, 0.07], x]) +
    .1 (PDF[NormalDistribution[.3, 0.1], x]) +
    0.1 (PDF[NormalDistribution[.4, 0.13], x]) +
    0.0 (PDF[NormalDistribution[.5, 0.15], x]) +
    0.1 (PDF[NormalDistribution[.8, 0.23], x]) +
    0.00 (PDF[NormalDistribution[1, 0.3], x]) +
    0.1 (PDF[NormalDistribution[1.2, 0.4], x]) +
    0.05 (PDF[NormalDistribution[1.5, 0.5], x]);
```

```
In[•]:= Dsu5 = 0.2 (PDF[NormalDistribution[.6, 0.2], x]) +
            .1 (PDF[NormalDistribution[.15, 0.05], x]) +
            .1 (PDF[NormalDistribution[.2, 0.07], x]) +
            .1 (PDF[NormalDistribution[.3, 0.1], x]) +
            0.1 (PDF[NormalDistribution[.4, 0.13], x]) +
            0.0 (PDF[NormalDistribution[.5, 0.15], x]) +
            0.1 (PDF[NormalDistribution[.8, 0.23], x]) +
            0.00 (PDF[NormalDistribution[1, 0.3], x]) +
            0.1 (PDF[NormalDistribution[1.2, 0.4], x]) +
            0.05 (PDF[NormalDistribution[1.5, 0.5], x]);
        Dsl5 = 0.2 (PDF[NormalDistribution[.6, 0.2], x]) +
            .1 (PDF[NormalDistribution[.15, 0.05], x]) +
            .1 (PDF[NormalDistribution[.2, 0.07], x]) +
            .1 (PDF[NormalDistribution[.3, 0.1], x]) +
            0.1 (PDF[NormalDistribution[.4, 0.13], x]) +
            0.0 (PDF[NormalDistribution[.5, 0.15], x]) +
            0.1 (PDF[NormalDistribution[.8, 0.23], x]) +
            0.00 (PDF[NormalDistribution[1, 0.3], x]) +
            0.1 (PDF[NormalDistribution[1.2, 0.4], x]) +
            0.05 (PDF[NormalDistribution[1.5, 0.5], x]);
```

```
In[•]:= Dsu6 = 0.1 (PDF[NormalDistribution[.6, 0.2], x]) +
            .1 (PDF[NormalDistribution[.15, 0.05], x]) +
            .1 (PDF[NormalDistribution[.2, 0.07], x]) +
            .1 (PDF[NormalDistribution[.3, 0.1], x]) +
            0.1 (PDF[NormalDistribution[.4, 0.13], x]) +
            0.0 (PDF[NormalDistribution[.5, 0.15], x]) +
            0.1 (PDF[NormalDistribution[.8, 0.23], x]) +
            0.00 (PDF[NormalDistribution[1, 0.3], x]) +
            0.1 (PDF[NormalDistribution[1.2, 0.4], x]) +
            0.05 (PDF[NormalDistribution[1.5, 0.5], x]);
        Dsl6 = 0.1 (PDF[NormalDistribution[.6, 0.2], x]) +
            .1 (PDF[NormalDistribution[.15, 0.05], x]) +
            .1 (PDF[NormalDistribution[.2, 0.07], x]) +
            .1 (PDF[NormalDistribution[.3, 0.1], x]) +
            0.1 (PDF[NormalDistribution[.4, 0.13], x]) +
            0.0 (PDF[NormalDistribution[.5, 0.15], x]) +
            0.1 (PDF[NormalDistribution[.8, 0.23], x]) +
            0.00 (PDF[NormalDistribution[1, 0.3], x]) +
            0.1 (PDF[NormalDistribution[1.2, 0.4], x]) +
            0.05 (PDF[NormalDistribution[1.5, 0.5], x]);
```

```
In[•]:= alignlist = {1, 1, 1, 1, 1, 1};
```

```
In[•]:= xrange = 3;
```

## a-e

In[●]:=

```
Dsu1 = 1 (PDF[NormalDistribution[.6, 0.2], x]) +
    0 (PDF[NormalDistribution[.15, 0.05], x]) +
    0 (PDF[NormalDistribution[.2, 0.07], x]) +
    0 (PDF[NormalDistribution[.3, 0.1], x]) +
    0 (PDF[NormalDistribution[.4, 0.13], x]) +
    0 (PDF[NormalDistribution[.5, 0.15], x]) +
    0 (PDF[NormalDistribution[.7, 0.23], x]) +
    0 (PDF[NormalDistribution[.8, 0.1], x]) +
    0 (PDF[NormalDistribution[.9, 0.3], x]);
Dsl1 = 1 (PDF[NormalDistribution[.6, 0.2], x]) +
    0 (PDF[NormalDistribution[.15, 0.05], x]) +
    0 (PDF[NormalDistribution[.2, 0.07], x]) +
    0 (PDF[NormalDistribution[.3, 0.1], x]) +
    0 (PDF[NormalDistribution[.4, 0.13], x]) +
    0 (PDF[NormalDistribution[.5, 0.15], x]) +
    0 (PDF[NormalDistribution[.7, 0.23], x]) +
    0 (PDF[NormalDistribution[.8, 0.1], x]) + 0 (PDF[NormalDistribution[.9, 0.3], x]);
```

In[●]:=

```
Dsu2 = .7 (PDF[NormalDistribution[.6, 0.2], x]) +
    0.0 (PDF[NormalDistribution[.15, 0.05], x]) +
    0.0 (PDF[NormalDistribution[.2, 0.07], x]) +
    0. (PDF[NormalDistribution[.3, 0.1], x]) +
    0. (PDF[NormalDistribution[.4, 0.13], x]) +
    .1 (PDF[NormalDistribution[.5, 0.15], x]) +
    .15 (PDF[NormalDistribution[.8, 0.2], x]) +
    0.0 (PDF[NormalDistribution[1, 0.25], x]) +
    0.0 (PDF[NormalDistribution[1.2, 0.3], x]);
Dsl2 = .7 (PDF[NormalDistribution[.6, 0.2], x]) +
    0.0 (PDF[NormalDistribution[.15, 0.05], x]) +
    0.0 (PDF[NormalDistribution[.2, 0.07], x]) +
    0. (PDF[NormalDistribution[.3, 0.1], x]) +
    0. (PDF[NormalDistribution[.4, 0.13], x]) +
    .1 (PDF[NormalDistribution[.5, 0.15], x]) +
    .15 (PDF[NormalDistribution[.8, 0.2 ], x]) +
    0.0 (PDF[NormalDistribution[1, 0.25], x]) +
    0.0 (PDF[NormalDistribution[1.2, 0.3], x]);
```

```
In[•]:= Dsu3 = 0.3 (PDF[NormalDistribution[.6, 0.2], x]) +
    .0 (PDF[NormalDistribution[.15, 0.05], x]) +
    .0 (PDF[NormalDistribution[.2, 0.07], x]) +
    .1 (PDF[NormalDistribution[.3, 0.2], x]) +
    0.1 (PDF[NormalDistribution[.4, 0.2], x]) +
    0.1 (PDF[NormalDistribution[.5, 0.15], x]) +
    0.5 (PDF[NormalDistribution[.8, 0.2], x]) +
    0.0 (PDF[NormalDistribution[1, 0.1], x]) +
    0.00 (PDF[NormalDistribution[1.2, 0.4], x]) +
    0.00 (PDF[NormalDistribution[1.5, 0.5], x]);
Dsl3 = 0.3 (PDF[NormalDistribution[.6, 0.2], x]) +
    .0 (PDF[NormalDistribution[.15, 0.05], x]) +
    .0 (PDF[NormalDistribution[.2, 0.07], x]) +
    .1 (PDF[NormalDistribution[.3, 0.2], x]) +
    0.1 (PDF[NormalDistribution[.4, 0.2], x]) +
    0.1 (PDF[NormalDistribution[.5, 0.15], x]) +
    0.5 (PDF[NormalDistribution[.8, 0.2], x]) +
    0.0 (PDF[NormalDistribution[1, 0.1], x]) +
    0.00 (PDF[NormalDistribution[1.2, 0.4], x]) +
    0.00 (PDF[NormalDistribution[1.5, 0.5], x]);
```

```
In[•]:= Dsu4 = 0.1 (PDF[NormalDistribution[.6, 0.3], x]) +
    .0 (PDF[NormalDistribution[.15, 0.05], x]) +
    0. (PDF[NormalDistribution[.2, 0.07], x]) +
    .1 (PDF[NormalDistribution[.3, 0.15], x]) +
    0.1 (PDF[NormalDistribution[.4, 0.2], x]) +
    0.1 (PDF[NormalDistribution[.5, 0.2], x]) +
    0.3 (PDF[NormalDistribution[.8, 0.2], x]) +
    0.2 (PDF[NormalDistribution[1, 0.1], x]) +
    0. (PDF[NormalDistribution[1.2, 0.4], x]) +
    0.0 (PDF[NormalDistribution[1.5, 0.5], x]);
Dsl4 = 0.1 (PDF[NormalDistribution[.6, 0.3], x]) +
    .0 (PDF[NormalDistribution[.15, 0.05], x]) +
    0. (PDF[NormalDistribution[.2, 0.07], x]) +
    .1 (PDF[NormalDistribution[.3, 0.15], x]) +
    0.1 (PDF[NormalDistribution[.4, 0.2], x]) +
    0.1 (PDF[NormalDistribution[.5, 0.2], x]) +
    0.3 (PDF[NormalDistribution[.8, 0.2], x]) +
    0.2 (PDF[NormalDistribution[1, 0.1], x]) +
    0. (PDF[NormalDistribution[1.2, 0.4], x]) +
    0.0 (PDF[NormalDistribution[1.5, 0.5], x]);
```

```
In[•]:= Dsu5 = 0.1 (PDF[NormalDistribution[.6, 0.3], x]) +
    .0 (PDF[NormalDistribution[.15, 0.05], x]) +
    .1 (PDF[NormalDistribution[.2, 0.4], x]) +
    .1 (PDF[NormalDistribution[.3, 0.3], x]) +
    0.1 (PDF[NormalDistribution[.4, 0.25], x]) +
    0.1 (PDF[NormalDistribution[.5, 0.3], x]) +
    0.1 (PDF[NormalDistribution[.8, 0.2], x]) +
    0.1 (PDF[NormalDistribution[.9, 0.2], x]) +
    0.1 (PDF[NormalDistribution[1, 0.2], x]) +
    0.3 (PDF[NormalDistribution[1.1, 0.1], x]);
Dsl5 = 0.1 (PDF[NormalDistribution[.6, 0.3], x]) +
    .0 (PDF[NormalDistribution[.15, 0.05], x]) +
    .1 (PDF[NormalDistribution[.2, 0.4], x]) +
    .1 (PDF[NormalDistribution[.3, 0.3], x]) +
    0.1 (PDF[NormalDistribution[.4, 0.25], x]) +
    0.1 (PDF[NormalDistribution[.5, 0.3], x]) +
    0.1 (PDF[NormalDistribution[.8, 0.2], x]) +
    0.1 (PDF[NormalDistribution[.9, 0.2], x]) +
    0.1 (PDF[NormalDistribution[1, 0.2], x]) +
    0.3 (PDF[NormalDistribution[1.1, 0.1], x]);
```

```
In[•]:= Dsu6 = 0.1 (PDF[NormalDistribution[.6, 0.3], x]) +
    .2 (PDF[NormalDistribution[.1, 0.3], x]) +
    .1 (PDF[NormalDistribution[.2, 0.4], x]) +
    .05 (PDF[NormalDistribution[.3, 0.3], x]) +
    0.05 (PDF[NormalDistribution[.4, 0.25], x]) +
    0.05 (PDF[NormalDistribution[.5, 0.3], x]) +
    0.05 (PDF[NormalDistribution[.8, 0.2], x]) +
    0.05 (PDF[NormalDistribution[.9, 0.2], x]) +
    0.2 (PDF[NormalDistribution[1., 0.2], x]) +
    0.45 (PDF[NormalDistribution[1.25, 0.1], x]);
Dsl6 = 0.1 (PDF[NormalDistribution[.6, 0.3], x]) +
    .2 (PDF[NormalDistribution[.1, 0.3], x]) +
    .1 (PDF[NormalDistribution[.2, 0.4], x]) +
    .05 (PDF[NormalDistribution[.3, 0.3], x]) +
    0.05 (PDF[NormalDistribution[.4, 0.25], x]) +
    0.05 (PDF[NormalDistribution[.5, 0.3], x]) +
    0.05 (PDF[NormalDistribution[.8, 0.2], x]) +
    0.05 (PDF[NormalDistribution[.9, 0.2], x]) +
    0.2 (PDF[NormalDistribution[1., 0.2], x]) +
    0.45 (PDF[NormalDistribution[1.25, 0.1], x]);
```

```
In[•]:= alignlist = {1, 1, 1, 1, 1, 1};
```

```
In[•]:= xrange = 3;
```

## a-f

*In[●]:=*

```
Dsu1 = 1 (PDF[NormalDistribution[.6, 0.2], x]) +
    0 (PDF[NormalDistribution[.15, 0.05], x]) +
    0 (PDF[NormalDistribution[.2, 0.07], x]) +
    0 (PDF[NormalDistribution[.3, 0.1], x]) +
    0 (PDF[NormalDistribution[.4, 0.13], x]) +
    0 (PDF[NormalDistribution[.5, 0.15], x]) +
    0 (PDF[NormalDistribution[.7, 0.23], x]) +
    0 (PDF[NormalDistribution[.8, 0.1], x]) +
    0 (PDF[NormalDistribution[.9, 0.3], x]);
Dsl1 = 1 (PDF[NormalDistribution[.6, 0.2], x]) +
    0 (PDF[NormalDistribution[.15, 0.05], x]) +
    0 (PDF[NormalDistribution[.2, 0.07], x]) +
    0 (PDF[NormalDistribution[.3, 0.1], x]) +
    0 (PDF[NormalDistribution[.4, 0.13], x]) +
    0 (PDF[NormalDistribution[.5, 0.15], x]) +
    0 (PDF[NormalDistribution[.7, 0.23], x]) +
    0 (PDF[NormalDistribution[.8, 0.1], x]) + 0 (PDF[NormalDistribution[.9, 0.3], x]);
```

*In[●]:=*

```
Dsu2 = .7 (PDF[NormalDistribution[.6, 0.2], x]) +
    0.01 (PDF[NormalDistribution[.15, 0.1], x]) +
    0.01 (PDF[NormalDistribution[.2, 0.2], x]) +
    0.01 (PDF[NormalDistribution[.3, 0.3], x]) +
    0. (PDF[NormalDistribution[.4, 0.13], x]) +
    .1 (PDF[NormalDistribution[.5, 0.15], x]) +
    .2 (PDF[NormalDistribution[.8, 0.3], x]) +
    0.0 (PDF[NormalDistribution[1, 0.25], x]) +
    0.0 (PDF[NormalDistribution[1.2, 0.3], x]);
Dsl2 = .7 (PDF[NormalDistribution[.6, 0.2], x]) +
    0.01 (PDF[NormalDistribution[.15, 0.1], x]) +
    0.01 (PDF[NormalDistribution[.2, 0.2], x]) +
    0.01 (PDF[NormalDistribution[.3, 0.3], x]) +
    0. (PDF[NormalDistribution[.4, 0.13], x]) +
    .1 (PDF[NormalDistribution[.5, 0.15], x]) +
    .2 (PDF[NormalDistribution[.8, 0.3 ], x]) +
    0.0 (PDF[NormalDistribution[1, 0.25], x]) +
    0.0 (PDF[NormalDistribution[1.2, 0.3], x]);
```

```
In[•]:= Dsu3 = 0.3 (PDF[NormalDistribution[.6, 0.2], x]) +
    .0 (PDF[NormalDistribution[.15, 0.05], x]) +
    .0 (PDF[NormalDistribution[.2, 0.07], x]) +
    .1 (PDF[NormalDistribution[.3, 0.2], x]) +
    0.1 (PDF[NormalDistribution[.4, 0.2], x]) +
    0.1 (PDF[NormalDistribution[.5, 0.15], x]) +
    0.5 (PDF[NormalDistribution[.9, 0.2], x]) +
    0.0 (PDF[NormalDistribution[1, 0.1], x]) +
    0.00 (PDF[NormalDistribution[1.2, 0.4], x]) +
    0.00 (PDF[NormalDistribution[1.5, 0.5], x]);
Dsl3 = 0.3 (PDF[NormalDistribution[.6, 0.2], x]) +
    .0 (PDF[NormalDistribution[.15, 0.05], x]) +
    .0 (PDF[NormalDistribution[.2, 0.07], x]) +
    .1 (PDF[NormalDistribution[.3, 0.2], x]) +
    0.1 (PDF[NormalDistribution[.4, 0.2], x]) +
    0.1 (PDF[NormalDistribution[.5, 0.15], x]) +
    0.5 (PDF[NormalDistribution[.9, 0.2], x]) +
    0.0 (PDF[NormalDistribution[1, 0.1], x]) +
    0.00 (PDF[NormalDistribution[1.2, 0.4], x]) +
    0.00 (PDF[NormalDistribution[1.5, 0.5], x]);
```

```
In[•]:= Dsu4 = 0.1 (PDF[NormalDistribution[.6, 0.2], x]) +
    .0 (PDF[NormalDistribution[.15, 0.05], x]) +
    .0 (PDF[NormalDistribution[.2, 0.07], x]) +
    .1 (PDF[NormalDistribution[.3, 0.2], x]) +
    0.1 (PDF[NormalDistribution[.4, 0.2], x]) +
    0.1 (PDF[NormalDistribution[.5, 0.15], x]) +
    0.3 (PDF[NormalDistribution[.7, 0.2], x]) +
    0.5 (PDF[NormalDistribution[1, 0.25], x]) +
    0.00 (PDF[NormalDistribution[1.2, 0.4], x]) +
    0.00 (PDF[NormalDistribution[1.5, 0.5], x]);
Dsl4 = 0.1 (PDF[NormalDistribution[.6, 0.2], x]) +
    .0 (PDF[NormalDistribution[.15, 0.05], x]) +
    .0 (PDF[NormalDistribution[.2, 0.07], x]) +
    .1 (PDF[NormalDistribution[.3, 0.2], x]) +
    0.1 (PDF[NormalDistribution[.4, 0.2], x]) +
    0.1 (PDF[NormalDistribution[.5, 0.15], x]) +
    0.3 (PDF[NormalDistribution[.7, 0.2], x]) +
    0.5 (PDF[NormalDistribution[1, 0.25], x]) +
    0.00 (PDF[NormalDistribution[1.2, 0.4], x]) +
    0.00 (PDF[NormalDistribution[1.5, 0.5], x]);
```

```
In[•]:= Dsu5 = 0.1 (PDF[NormalDistribution[.6, 0.3], x]) +
    .0 (PDF[NormalDistribution[.15, 0.05], x]) +
    .0 (PDF[NormalDistribution[.2, 0.07], x]) +
    .1 (PDF[NormalDistribution[.3, 0.2], x]) +
    0.1 (PDF[NormalDistribution[.4, 0.3], x]) +
    0.1 (PDF[NormalDistribution[.5, 0.3], x]) +
    0.1 (PDF[NormalDistribution[.8, 0.3], x]) +
    0.3 (PDF[NormalDistribution[1, 0.25], x]) +
    0.50 (PDF[NormalDistribution[1.2, 0.3], x]) +
    0.00 (PDF[NormalDistribution[1.5, 0.5], x]);
Dsl5 = 0.1 (PDF[NormalDistribution[.6, 0.3], x]) +
    .0 (PDF[NormalDistribution[.15, 0.05], x]) +
    .0 (PDF[NormalDistribution[.2, 0.07], x]) +
    .1 (PDF[NormalDistribution[.3, 0.2], x]) +
    0.1 (PDF[NormalDistribution[.4, 0.3], x]) +
    0.1 (PDF[NormalDistribution[.5, 0.3], x]) +
    0.1 (PDF[NormalDistribution[.8, 0.3], x]) +
    0.3 (PDF[NormalDistribution[1, 0.25], x]) +
    0.50 (PDF[NormalDistribution[1.2, 0.3], x]) +
    0.00 (PDF[NormalDistribution[1.5, 0.5], x]);
```

```
In[•]:= Dsu6 = 0.05 (PDF[NormalDistribution[.6, 0.3], x]) +
    .05 (PDF[NormalDistribution[.1, 0.2], x]) +
    .05 (PDF[NormalDistribution[.2, 0.3], x]) +
    .05 (PDF[NormalDistribution[.3, 0.4], x]) +
    0.05 (PDF[NormalDistribution[.4, 0.3], x]) +
    0.05 (PDF[NormalDistribution[.5, 0.3], x]) +
    0.1 (PDF[NormalDistribution[.8, 0.4], x]) +
    0.1 (PDF[NormalDistribution[1, 0.25], x]) +
    0.30 (PDF[NormalDistribution[1.2, 0.3], x]) +
    0.50 (PDF[NormalDistribution[1.5, .4], x]);
Dsl6 = 0.05 (PDF[NormalDistribution[.6, 0.3], x]) +
    .05 (PDF[NormalDistribution[.1, 0.2], x]) +
    .05 (PDF[NormalDistribution[.2, 0.3], x]) +
    .05 (PDF[NormalDistribution[.3, 0.4], x]) +
    0.05 (PDF[NormalDistribution[.4, 0.3], x]) +
    0.05 (PDF[NormalDistribution[.5, 0.3], x]) +
    0.1 (PDF[NormalDistribution[.8, 0.4], x]) +
    0.1 (PDF[NormalDistribution[1, 0.25], x]) +
    0.30 (PDF[NormalDistribution[1.2, 0.3], x]) +
    0.50 (PDF[NormalDistribution[1.5, .4], x]);
```

```
In[•]:= alignlist = {1, 1, 1, 1, 1, 1};
```

```
In[•]:= xrange = 3;
```

### Figure 7 Amphistomatous asymmetric lower surface closing with upper surface fixed

```
In[•]:= Dsu1 =
          0.1 PDF[NormalDistribution[.2, .2], x] + 0.9 PDF[NormalDistribution[.1, .05], x];
        Dsl1 = 0.1 PDF[NormalDistribution[1, 1], x] + 0.9 PDF[NormalDistribution[0, .8], x];

In[•]:= Dsu2 =
          0.1 PDF[NormalDistribution[.2, .2], x] + 0.9 PDF[NormalDistribution[.1, .05], x];
        Dsl2 = 0.1 PDF[NormalDistribution[1, 1], x] + 0.9 PDF[NormalDistribution[0, .2], x];

In[•]:= Dsu3 =
          0.1 PDF[NormalDistribution[.2, .2], x] + 0.9 PDF[NormalDistribution[.1, .05], x];
        Dsl3 = 0.1 PDF[NormalDistribution[1, 1], x] + 0.9 PDF[NormalDistribution[0, .1], x];

In[•]:= Dsu4 =
          0.1 PDF[NormalDistribution[.2, .2], x] + 0.9 PDF[NormalDistribution[.1, .05], x];
        Dsl4 = 0.1 PDF[NormalDistribution[1, 1], x] + 0.9 PDF[NormalDistribution[0, .05], x];

In[•]:= Dsu5 =
          0.1 PDF[NormalDistribution[.2, .2], x] + 0.9 PDF[NormalDistribution[.1, .05], x];
        Dsl5 = 0.1 PDF[NormalDistribution[1, 1], x] + 0.9 PDF[NormalDistribution[0, .025], x];

In[•]:= Dsu6 =
          0.1 PDF[NormalDistribution[.2, .2], x] + 0.9 PDF[NormalDistribution[.1, .05], x];
        Dsl6 = 0.1 PDF[NormalDistribution[1, 1], x] + 0.9 PDF[NormalDistribution[0, .01], x];

In[•]:= alignlist = {1, 1, 1, 1, 1, 1};

In[•]:= xrange = 1.6;
```

### Figure 8 Amphistomatous asymmetric upper surface closing with lower surface fixed

```
In[•]:= Dsu1 =
          0.1 PDF[NormalDistribution[.2, .2], x] + 0.9 PDF[NormalDistribution[.5, .5], x];
        Dsl1 = 0.1 PDF[NormalDistribution[1, 1], x] + 0.9 PDF[NormalDistribution[0, .1], x];

In[•]:= Dsu2 =
          0.1 PDF[NormalDistribution[.2, .2], x] + 0.9 PDF[NormalDistribution[.4, .4], x];
        Dsl2 = 0.1 PDF[NormalDistribution[1, 1], x] + 0.9 PDF[NormalDistribution[0, .1], x];
```

```
In[•]:= Dsu3 =
          0.1 PDF[NormalDistribution[.2, .2], x] + 0.9 PDF[NormalDistribution[.3, .3], x];
        Dsl3 = 0.1 PDF[NormalDistribution[1, 1], x] + 0.9 PDF[NormalDistribution[0, .1], x];

In[•]:= Dsu4 =
          0.1 PDF[NormalDistribution[.2, .2], x] + 0.9 PDF[NormalDistribution[.2, .2], x];
        Dsl4 = 0.1 PDF[NormalDistribution[1, 1], x] + 0.9 PDF[NormalDistribution[0, .1], x];

In[•]:= Dsu5 =
          0.1 PDF[NormalDistribution[.2, .2], x] + 0.9 PDF[NormalDistribution[.15, .15], x];
        Dsl5 = 0.1 PDF[NormalDistribution[1, 1], x] + 0.9 PDF[NormalDistribution[0, .1], x];

In[•]:= Dsu6 =
          0.1 PDF[NormalDistribution[.2, .2], x] + 0.9 PDF[NormalDistribution[.1, .1], x];
        Dsl6 = 0.1 PDF[NormalDistribution[1, 1], x] + 0.9 PDF[NormalDistribution[0, .1], x];

In[•]:= alignlist = {1, 1, 1, 1, 1, 1};

In[•]:= xrange = 1.6;
```
