## Supplementary material for "Ghosts in the machine: Shifting distributions of temperature and stomatal aperture manifest as artifactual behavior in leaf gas exchange variables": Notes S2

```
In[•]:= Remove["Global`*"]
```

Remove: There are no symbols matching "Global`*".

### Model Summary

Hypostomatous solution of independent flux solution with E net ternary effects and cuticular transpiration.
When doing gas ex for this experiment (lowA=0) what you see is A and ciu, so State 1 builds an ‘effective’ A/ci curve with a reference distribution. Model uses Farquhar model as a function of chloroplast ci (cc). Uses amphistomatous ci model with lower surface gs set to zero to solve for internal ci gradient. For Ohmic quantities calculated from GX, there is no way to estimate gias as there is for two cuvette experiment on amphistomatous leaves, so it is folded into gm by defining the latter as the proportionality equal to A/(ci-cc). Note that arbitrarily “upper” is the stomatal bearing surface, but A is uniform through thickness so it does not matter.

Note: Ohmic values assume lower gs=0 (again, net cuticular). If use a non-zero cuticular conductance “xt” then have to change definitions of ohmic values and errors to account for adding both surfaces in parallel.

### Specify distributions and alignment for all simulations

```
In[•]:= Dsu1 = 0.5 (PDF[NormalDistribution[.6, 0.15], x]) +
           0.5 (PDF[NormalDistribution[.6, 0.15], x]);
        Dsl1 = 0.5 (PDF[NormalDistribution[.6, 0.15], x]) +
           0.5 (PDF[NormalDistribution[.6, 0.15], x]);
```

```
In[•]:= Dsu2 = 0.5 (PDF[NormalDistribution[0.5, 0.15], x]) +
           0.5 (PDF[NormalDistribution[.7, 0.15], x]);
        Dsl2 = 0.5 (PDF[NormalDistribution[.6, 0.15], x]) +
           0.5 (PDF[NormalDistribution[.6, 0.15], x]);
```

```
In[•]:= Dsu3 = 0.5 (PDF[NormalDistribution[.4 , 0.15], x]) +
            0.5 (PDF[NormalDistribution[.8, 0.15], x]);
        Dsl3 = 0.5 (PDF[NormalDistribution[.6, 0.15], x]) +
            0.5 (PDF[NormalDistribution[.6, 0.15], x]);

In[•]:= Dsu4 = 0.5 (PDF[NormalDistribution[0.3, 0.1], x]) +
            0.5 (PDF[NormalDistribution[.9, 0.15], x]);
        Dsl4 = 0.5 (PDF[NormalDistribution[.6, 0.15], x]) +
            0.5 (PDF[NormalDistribution[.6, 0.15], x]);

In[•]:= Dsu5 = 0.5 (PDF[NormalDistribution[0.2, 0.05], x]) +
            0.5 (PDF[NormalDistribution[1, 0.2], x]);
        Dsl5 = 0.5 (PDF[NormalDistribution[.6, 0.15], x]) +
            0.5 (PDF[NormalDistribution[.6, 0.15], x]);

In[•]:= Dsu6 = 0.5 (PDF[NormalDistribution[0.1, 0.03], x]) +
            0.5 (PDF[NormalDistribution[1.1, 0.2], x]);
        Dsl6 = 0.5 (PDF[NormalDistribution[.6, 0.15], x]) +
            0.5 (PDF[NormalDistribution[.6, 0.15], x]);

In[•]:= alignlist = {1, 1, 1, 1, 1, 1};

In[•]:= xrange = 1.6;
```

### Areole ci model: Dimensional parameters non-varying, with energy balance Rn=H + $\lambda$E.

```
In[•]:= R = 8.3145; (*gas constant Joules per mole per Kelvin*)

In[•]:= Patm = 1.013 × 10^5 ;(*atm pressure in Pa*)

In[•]:= Ta = 273.15 + 28.31(* air temp *)
Out[•]=
        301.46

In[•]:= λ = 44 000;(* *)

In[•]:= RN = 0.6 × 0.01 λ; (* nominal for gsu=600 mmol and dX 0.01; λE W m-2; E= 6 mmol *)
```

In[•]:= $$\chi[\text{rh\_}, \theta\_] := \text{rh} \left(1.28 \; \frac{R \, 298.15}{\text{Patm}} \; \text{Exp}\left[-\frac{44\,000}{R} \left(\frac{1}{\theta} - \frac{1}{298.15}\right)\right]\right)$$

```
In[•]:= χa = χ[.75, Ta];

In[•]:= AF = 1; (* Increase in effective area for sensible transport due to lateral
         diffusino o fheat on leaf surface. MakesMkes sensible more efficient
         as would in psatially explicit model wehre heat could flow laterally *)
```

```
In[•]:= kvh = AF .026;(* heat cond air J m-2 s-1 K-1*)

In[•]:= cD = 40.2 * 2.5×10^-5 ;
        (* molar vol  air times diff water vapor scaled to co2, molar conductivity *)

In[•]:= δ = cD / 2; (* mol m-2 s-1 , 1.5 to 3 for high fan speed LI 6800 *)

In[•]:= Anum = 100; (* Number of distinct areoles for discretization *)

In[•]:= L = 200×10^-6; (*  m leaf thickness cotton *)

In[•]:= τ = 1; (* tortuosity, path/length squared, max plausible? *)
        ϕ = 0.5 ; (* air fraction *)

In[•]:= (*cu= 400 *10^-6;  mol co2 /  mol air,
        actually is mole fraction not concentration  *)
        (*cl= 400 *10^-6;*)

In[•]:= Atot = 18×10^-6 ;(*umol m-2 s-1*)

In[•]:= Amin = 4×10^-6;

In[•]:= Amax = 36×10^-6;

In[•]:= gias = 1 / ((τ L)/(ϕ cD)); (* mol/m2/s, all water conductances have this unit *)

In[•]:= γm = gias
Out[•]=
        2.5125

In[•]:= giasc = gias / 1.6; (* convert to co2 *)

In[•]:= gm = .2; (* 0.1 mol m-2 s-1*)

In[•]:= ct = 0.0; (* Boyer & Kimimatsu says cuticular
         conductance to CO2 40x lower than for water,
        so best thing is to model E as net any cuticular effects,
        If make non-zero than CO2 is 1.6 times slower than water as in vapor
          phase (wrong for liquid phase due to solubility differences) *)
        ctk = ct / Anum;
```

#### Farquhar model parameters and functions: these assume a leaf area basis

```
In[•]:= vcm = 100×10^-6 ;(* 125 base mol m-2 s-2 Vc max *)

In[•]:= Kc = 318×10^-6 ; (* 318 base Michaelis constant for co2, mol mol-1 *)

In[•]:= Ko = 0.471; (* Michaelis constant for o2, mol mol-1 *)

In[•]:= O2 = 0.21 ;(* mole fraction O2 *)

In[•]:= J = 300×10^-6; (* mol e- m-2 s-1*)
```

```
In[•]:= Rd = 0; (* dark respiration rate*)

In[•]:= calist = {50, 100, 150, 200, 250, 300, 350, 400, 450} 10^-6;
        (* mol fraction of co2: restricted to Range where Av applies *)

In[•]:= Γ = 40 × 10^-6; (* co2 compensation mole fraction without dark Rd*)
```

In[•]:= $Av = \dfrac{vcm\,(cc - \Gamma)}{Abs[cc] + Kc\left(1 + \frac{O2}{Ko}\right)} - Rd;$ (*c limited *)

In[•]:= $Aj = \dfrac{J\,(cc - \Gamma)}{4\,(Abs[cc] + 2\,\Gamma)} - Rd;$ (*c saturated EJ limited *)

#### Dummy variables for the surface conductances of an areole and comp specific A

```
In[•]:= gu;(* water units, converted to c unitsin solution,
        gs upper, scale to whole leaf when pasing to
         solution to match Farquhar model scale of vcmax: mol/m2/s *)

In[•]:= gl;(* water units, converted to c unitsin solution,
        gs lower, scale to whole leaf when pasing to
         solution to match Farquhar model scale of vcmax: mol/m2/s *)

In[•]:= A; (* scaled to whole leaf,
        so divide total across all areoles by num of areoles Anum.*)

In[•]:= cl;

In[•]:= cu;
```

#### Non-Dimensional parameters

In[•]:= $\Delta c = 1.6\,\dfrac{A\,\tau\,L}{\phi\,cD};$ (* char mol frac diff,
if all A diffused whole thickness. Small! *)

In[•]:= $cU = \dfrac{cu}{\Delta c};$ (* upper cuvette co2 versus drop across leaf
if all A diffused across whole leaf: say 400/40 umol *)

$cL = \dfrac{cl}{\Delta c};$

$BU = \dfrac{gu\,\tau\,L}{\phi\,cD};$ (*ratio of upper gs to g for ias, say 800 vs 500 mmol/m2/s *)

$BL = \dfrac{gl\,\tau\,L}{\phi\,cD};$

#### Dimensional Solution: CO2 concentration profile in mol/mol for an areole based

##### on observed surface conductances and A

In[•]:= $$a1 = BU \frac{BL\, BU\, cU + BU\, cU + BL\, cL - 0.5\, BL - 1}{(BL\, BU + BU + BL)} - BU\, cU;$$

In[•]:= $$a2 = \frac{BU\, cU + BL\, cL - 0.5\, BL + BL\, BU\, cU - 1}{(BL\, BU + BU + BL)};$$

In[•]:= $$c[gu\_, gl\_, A\_] := \text{Evaluate}\left[\Delta c \left(\frac{z\wedge 2}{2\, L\wedge 2} + a1 \frac{z}{L} + a2\right)\right]$$

```
(* mol/mol  CO2 *)
```

##### State colors for distributions plots

In[•]:=

```
clist = {Black, Blue, Green, Red, Orange, Magenta};
```

### 1. Create bimodal distribution of stomatal conductances as function of instances on y axis

##### Specify upper and lower gs distributions (normalized to leaf area), alignment (1,0), and # of areoles for discretization (Anum)

In[•]:=

```
State = 1;
align = alignlist〚State〛;
(* set alighment to 1 for upper low matched to lower low gs,
or 0 for upper low matched to lower high gs *)
(* number of areoles *)
```

In[•]:=

```
ToExpression["γu=" <> "Dsu" <> ToString[Evaluate[State]]]
```

Out[•]=

$$2.65962\, e^{-22.2222\, (-0.6+x)^2}$$

In[•]:=

```
ToExpression["γl=" <> "Dsl" <> ToString[Evaluate[State]]]
```

Out[•]=

$$2.65962\, e^{-22.2222\, (-0.6+x)^2}$$

##### Find normalization condition: Laisk eq 4 such that y axis is proportion of all stomata/leaf area characterized by that conductance value given by the x axis

In[•]:= $$norm = \text{Re}\left[\int_0^\infty \gamma u \, dx\right]$$

Out[•]=

0.999968

*In[•]:=* **ɣun = ɣu / norm**

*Out[•]=*

$$2.6597\, e^{-22.2222\,(-0.6+x)^2}$$

*In[•]:=*

$$\text{Re}\left[\int_0^{\infty} \gamma\text{un}\, dx\right]$$

*Out[•]=*

1.

*In[•]:=*

```
p = Plot[ɣun, {x, 0, xrange}, PlotRange → All, PlotStyle → {clist〚State〛, Thick}]
```

*Out[•]=*

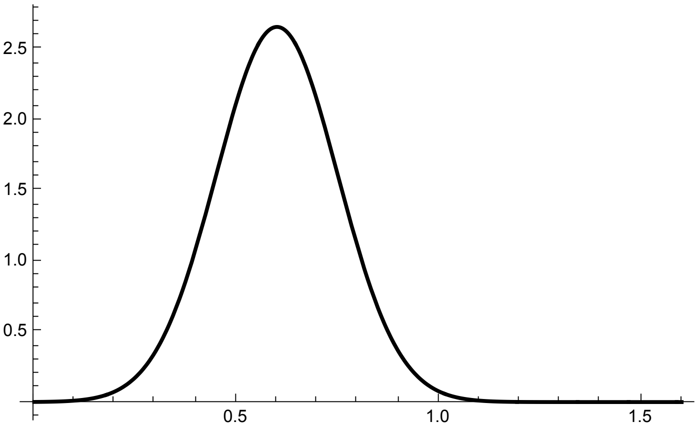



#### What is the mean values of this distribution of conductances?

*In[•]:=*

$$\text{gsu} = \text{Re}\left[\int_0^{\infty} \gamma\text{un}\; x\, dx\right]$$

*Out[•]=*

0.60002

#### Try to discretize gs; first find the bounding gs values from low to high that describe equal fractions of leaf area

*In[•]:=*

```
Clear[y]
```

*In[•]:=*

```
gint = Table[0, Anum];
```

*In[•]:=*

```
areole = Table[0, Anum];
```

*In[•]:=*

$$\text{Do}\Big[\text{sol} = \text{NSolve}\left[\int_0^{y} \gamma\text{un}\, dx == i / \text{Anum},\ y,\ \text{Reals}\right];$$

```
 areole〚i〛 = i / Anum - (i - 1) / Anum;
 y = y /. sol;
 gint〚i〛 = y〚1〛;
 Clear[y], {i, 1, Anum - 1}]
```

*In[●]:=* $\text{SolL} = \text{NSolve}\left[\int_0^y \gamma\text{un}\, dx == .99999,\ y,\ \text{Reals}\right]$

*Out[●]=*

$\{\{y \to 1.23973\}\}$

*In[●]:=*

```
yL = y /. SolL
```

*Out[●]=*

```
{1.23973}
```

*In[●]:=*

```
gint〚Anum〛 = yL〚1〛
```

*Out[●]=*

```
1.23973
```

##### Find the average value of gs for each of these intervals and add cuticular conductance in parallel

*In[●]:=*

```
gdisc = Table[0, Length[gint]];
```

*In[●]:=* $\text{gdisc}[\![1]\!] = \text{ctk} + \text{Re}\left[\int_0^{\text{gint}[\![1]\!]} \gamma\text{un}\ x\, dx\right]$

*Out[●]=*

```
0.00201119
```

*In[●]:=* $\text{Do}\left[\text{gdisc}[\![i]\!] = \text{ctk} + \text{Re}\left[\int_{\text{gint}[\![i-1]\!]}^{\text{gint}[\![i]\!]} \gamma\text{un}\ x\, dx\right],\ \{i, 2, \text{Anum}\}\right]$

##### gdisc are the average conductances for each equal area patch of areole (1/L): sum them up to find the global average (equal weights add to 1)

*In[●]:=* $\sum_{i=1}^{\text{Anum}} \text{gdisc}[\![i]\!]$

*Out[●]=*

```
0.600007
```

---

#### Lower surface

##### Try to discretize gs; first find the bounding gs values from low to high that describe equal fractions of leaf area

*In[●]:=*

```
Clear[y]
```

*In[●]:=*

```
gintl = Table[ctk, Anum];
```

*In[●]:=*

```
areole = Table[0, Anum];
```

#### Find the average value of gs for each of these intervals

```
In[•]:= gdiscl = Table[ctk, Length[gint]];
```

#### gdisc are the average conductances for each equal area patch of areole (1/L): sum them up to find the global average (equal weights add to 1)

*In[•]:=* $$\text{gsu} = \sum_{i=1}^{\text{Anum}} \text{gdisc}[\![i]\!] \; ;$$

*In[•]:=* $$\text{gsl} = \sum_{i=1}^{\text{Anum}} \text{gdiscl}[\![i]\!]$$

```
Out[•]=
        0.
```

#### Plot areole by areole conductances: upper, lower total (in parallel for CO2 uptake, not inert gas transport)

```
In[•]:= pu = ListPlot[Anum * gdisc, PlotStyle → clist〚State〛];

In[•]:= pl = ListPlot[Anum * gdiscl, PlotStyle → clist〚State〛];

In[•]:= gdiscT = Table[0, Anum];

In[•]:= Do[gdiscT〚i〛 = Anum (gdisc〚i〛 + gdiscl〚i〛), {i, 1, Anum}]

In[•]:= pT = ListPlot[gdiscT, PlotStyle → clist〚State〛];
```

#### Describe normalized dispersion of areole conductances around mean for upper surface

```
In[•]:= sqergsu = Table[0, Anum];

In[•]:= Do[sqergsu〚i〛 = (Anum gdisc〚i〛 - gsu)^2, {i, 1, Anum}]

In[•]:= RMSEU = Sqrt[Total[sqergsu] / Anum];

In[•]:= NRMSEU = RMSEU / gsu;
```

### Calculations of areole by areole

As vcmax is scaled to whole leaf, need to solve each areole as if it were a whole leaf: gs is re-normalized to whole leaf by Anum, and when totaling Ak to find gas exchange observed value (whole leaf) divide total by Anum.

Declare variables

```
In[•]:= Ak = Table[Symbol["A" <> ToString[i]], {i, Anum}];

In[•]:= Avk = Table[0, Length[Anum]];

In[•]:= solk = Table[0, Anum];
        ciUk = Table[0, Anum];
        ciLk = Table[0, Anum];
        AUk = Table[0, Anum];
        ALk = Table[0, Anum];
        At = Table[Atot, Length[Ak]];
        Aktot = Table[0, Anum];
        lowA = Table[0, Anum];
        highA = Table[0, Anum];
        avgc = Table[0, Anum];
        cck = Table[0, Anum];
        fc = Table[0, Anum];
        sol = Table[0, Length[calist]]

Out[•]=
        {0, 0, 0, 0, 0, 0, 0, 0, 0}
```

Create a table of areole solutions to be solved for individual Aks and cl given stomatal distributions and cu.

```
In[•]:= Do[fc〚i〛 = c[Anum gdisc〚i〛, Anum gdiscl〚i〛, Ak〚i〛], {i, 1, Anum}]
        (* At this point Ak is a list of variables A1,A2...A100 *)

In[•]:= fc;
```

Find expressions (using true conductances) for avg ci and cc,k to feed into Farquhar model to find areole specific A (Ak)

In[•]:= $$\text{avgc} = \frac{1}{L} \int_0^L \text{fc} \, dz;$$

```
In[•]:= cck = avgc - Ak / gm;
```

#### Find expressions for fluxes of CO2 from each areole as functions of Ak and cl

*In[•]:=* $\text{lowA} = -\frac{\phi\ \text{cD}}{1.6\ \tau}\ \partial_z\ \text{fc}\ /.\ \ z \to L;$

*In[•]:=* $\text{highA} = -\frac{\phi\ \text{cD}}{1.6\ \tau}\ \partial_z\ \text{fc}\ /.\ \ z \to 0;$

#### Find expressions for Farquhar model A for each areole Avk from avg ci expressions as functions of Ak and cl and start equation list with constraint all lower fluxes sum to zero

```
In[•]:= Avk = Av /. cc → cck;

In[•]:= EQlist = Table[0, Anum + 1];

In[•]:= EQlist〚1〛 = cl == cu;

In[•]:= EQlist;
```

#### Add equalities between Farquhar model total assimilation per areole ‘Avk’ and total flux across upper and lower surfaces ‘highA-lowA’ (note sign convention: lower out is positive)

```
In[•]:= Do[ EQlist〚i + 1〛 = Avk〚i〛 == highA〚i〛 - lowA〚i〛, {i, 1, Anum}]
        seeds = Table[0, Anum + 1];

In[•]:= seeds〚1〛 = Transpose[{cl, cu}];

In[•]:= Aseed = Transpose[{Ak, At}];

In[•]:= Do[seeds〚i + 1〛 = Aseed〚i〛, {i, 1, Anum}];
```

#### Find solution to system for areole specific Ak and cu.<br>Loop through all ca values for A/ci curve, setting cu to ca and then solving system and building table of solutions for each ca.

```
In[•]:= seeds;

In[•]:= Do[ca = calist〚j〛;
         EQlistcu = EQlist /. cu → calist〚j〛;
         seedscu = seeds /. cu → calist〚j〛;
         sol〚j〛 = FindRoot[EQlistcu, seedscu,  MaxIterations → 200], {j, 1, Length[calist]}]
```

##### Pull out particular solutions at ca=400 ‘calist[[8]]’ for all areole assimilation rates ‘Ak’ and and all areole ci gradients ‘fc.’

```
In[•]:= Aksol = Ak /. sol〚8〛 /. cu → calist〚8〛;

In[•]:= fcsol = fc /. sol〚8〛 /. cu → calist〚8〛;
```

##### Find upper and lower ci cl

```
In[•]:= ciUk = fcsol /. z → 0 /. cu → calist〚8〛;

In[•]:= ciLk = fcsol /. z → L /. cu → calist〚8〛;

In[•]:= clow = cl /. sol〚8〛 /. cu → calist〚8〛;

In[•]:= dcik = (ciUk - ciLk); (* dci for each areole *)
```

##### Find areole scale fluxes (pos is inward: sum for each leaf surface and add for total A) from cu=400 sol

```
In[•]:= Do[AUk〚i〛 = gdisc〚i〛/1.6 (cu - ciUk〚i〛), {i, 1, Anum}]

In[•]:= Do[ALk〚i〛 = gdiscl〚i〛/1.6 (clow - ciLk〚i〛), {i, 1, Anum}]

In[•]:= Do[Aktot〚i〛 = AUk〚i〛 + ALk〚i〛 /. cu → calist〚8〛, {i, 1, Anum}]
```

#### Check solution conserves CO2

##### Find average ci and cc in each individual areole

```
In[•]:= cikM = avgc /. sol〚8〛 /. cu → calist〚8〛;
        cckM = cikM - Aksol / gm;
```

##### Find A for each areole based on avg cc and Av Farquhar model (should match Ak as used avg cc to drive areole model)

```
In[•]:= AvkMcc = 10^6 Av /. cc → cckM /. cu → calist〚8〛; (* areole scale Farquhar model *)
```

##### Find totals at leaf level for different representations of total A

```
In[•]:= 10^6 Total[Aksol] / Anum (* Areole  solutions for Ak *)

Out[•]=
        24.5368
```

*In[•]:=*

```
10^6 Total[Aktot] (* Sum upper and lower CO2 fluxes for each areole *)
```

*Out[•]=*

```
24.5368
```

*In[•]:=*

```
Total[AvkMcc] / Anum
 (* Areole scale Farquahr model mean, should be exactly Aktot *)
```

*Out[•]=*

```
24.5368
```

*In[•]:=*

```
10^6 Av /. cc → Total[cckM] / Anum
   (* Farquhar model inverted at leaf scale based on average areole mean ci *)
```

*Out[•]=*

```
24.5564
```

#### Check upper and lower individual areole fluxes of CO2:

*In[•]:=*

```
AUksol = Table[0, Anum];
ALksol = Table[0, Anum];
Do[AUksol〚i〛 = gdisc〚i〛/1.6 (cu - ciUk〚i〛) /. cu → calist〚8〛, {i, 1, Anum}];
Do[ALksol〚i〛 = gdiscl〚i〛/1.6 (clow - ciLk〚i〛), {i, 1, Anum}];
AUksol 10^6 Anum;
ALksol 10^6 Anum;
(AUksol + ALksol) 10^6 Anum;
Total[ALksol] (* Expected value zero *)
```

*Out[•]=*

```
0.
```

#### Energy balance at areole scale: simple balance of dominant terms: absorbed radiation, sensible and latent heat: $RN=H+\lambda E$. As the areole heats up, driving force increases but so does H, leading to inhomogenous Ek.

*In[•]:=*

```
ETk = Table[0, Anum];
```

*In[•]:=*

```
dXk = Table[0, Anum];
VPDk = Table[0, Anum];
Tk = Table[0, Anum];
RNk = Table[RN, Anum]; (* solving energy balance on leaf area basis *)
```

*In[•]:=*

```
H = Table[0, Anum];
```

```
In[•]:= Do[Tk⟦i⟧ = Tl /. FindRoot[
    RNk⟦i⟧ == (λ (1 / (Anum gdisc⟦i⟧) + δ / cD) ^ -1) (χ[1, Tl] - χa) + 2 kvh / δ (Tl - Ta),
    {Tl, Ta}, MaxIterations → 200], {i, 1, Anum}]
```

```
In[•]:= Tk - 273.15
Out[•]=
{29.8464, 29.5877, 29.4854, 29.4179, 29.3671, 29.326, 29.2914, 29.2615, 29.2349,
 29.2111, 29.1894, 29.1694, 29.151, 29.1337, 29.1175, 29.1022, 29.0877, 29.0739,
 29.0608, 29.0482, 29.0361, 29.0244, 29.0132, 29.0023, 28.9918, 28.9816,
 28.9716, 28.962, 28.9525, 28.9433, 28.9343, 28.9255, 28.9169, 28.9085, 28.9001,
 28.892, 28.884, 28.876, 28.8683, 28.8606, 28.853, 28.8455, 28.8381, 28.8308,
 28.8235, 28.8163, 28.8092, 28.8021, 28.7951, 28.7882, 28.7812, 28.7743,
 28.7675, 28.7607, 28.7539, 28.7471, 28.7403, 28.7336, 28.7268, 28.7201,
 28.7133, 28.7066, 28.6998, 28.693, 28.6862, 28.6793, 28.6725, 28.6656,
 28.6586, 28.6516, 28.6445, 28.6374, 28.6302, 28.6229, 28.6155, 28.608,
 28.6004, 28.5927, 28.5848, 28.5768, 28.5685, 28.5601, 28.5515, 28.5426,
 28.5335, 28.524, 28.5142, 28.5039, 28.4932, 28.4819, 28.4699, 28.4571,
 28.4433, 28.4282, 28.4114, 28.3923, 28.3699, 28.342, 28.3033, 28.2217}
```

```
In[•]:= Ta - 273.15
Out[•]=
28.31
```

```
In[•]:= Do[dXk⟦i⟧ = (χ[1, Tk⟦i⟧] - χa), {i, 1, Anum}];
```

```
In[•]:= dXk
Out[•]=
{0.0130595, 0.012443, 0.0122015, 0.012043, 0.0119238, 0.0118278, 0.0117471,
 0.0116773, 0.0116156, 0.0115602, 0.0115099, 0.0114636, 0.0114208, 0.0113809,
 0.0113434, 0.0113081, 0.0112747, 0.0112429, 0.0112126, 0.0111836, 0.0111557,
 0.0111289, 0.0111031, 0.0110781, 0.0110539, 0.0110305, 0.0110077, 0.0109855,
 0.0109639, 0.0109428, 0.0109222, 0.0109021, 0.0108824, 0.010863, 0.010844,
 0.0108254, 0.010807, 0.010789, 0.0107712, 0.0107537, 0.0107364, 0.0107193,
 0.0107025, 0.0106858, 0.0106693, 0.0106529, 0.0106367, 0.0106207,
 0.0106047, 0.0105889, 0.0105732, 0.0105575, 0.010542, 0.0105265, 0.0105111,
 0.0104957, 0.0104804, 0.010465, 0.0104498, 0.0104345, 0.0104192, 0.0104039,
 0.0103886, 0.0103732, 0.0103578, 0.0103424, 0.0103269, 0.0103113,
 0.0102955, 0.0102797, 0.0102638, 0.0102477, 0.0102314, 0.010215, 0.0101984,
 0.0101815, 0.0101644, 0.010147, 0.0101293, 0.0101112, 0.0100928, 0.0100739,
 0.0100545, 0.0100346, 0.0100141, 0.00999287, 0.00997083, 0.00994787,
 0.00992384, 0.00989855, 0.00987176, 0.00984315, 0.0098123, 0.00977862,
 0.00974123, 0.00969877, 0.00964887, 0.0095869, 0.009501, 0.00932067}
```

```
In[•]:= Do[ETk⟦i⟧ = dXk⟦i⟧ ((1 / (Anum gdisc⟦i⟧) + δ / cD) ^ -1), {i, 1, Anum}]
```

*In[•]:=* **ETk;**

*In[•]:=* **λE = λ ETk;**

*In[•]:=* **Do[H〚i〛 = 2 kvh / δ (Tk〚i〛 – Ta), {i, 1, Anum}]**

*In[•]:=* **H;**

*In[•]:=* **Do[VPDk〚i〛 = dXk〚i〛 Patm 10^–3, {i, 1, Anum}]**

*In[•]:=*
$$dXM = (1/Anum) \sum_{i=1}^{Anum} dXk[\![i]\!]$$

*Out[•]=*

0.010661

*In[•]:=*
$$VPDM = (1/Anum) \sum_{i=1}^{Anum} VPDk[\![i]\!]$$

*Out[•]=*

1.07996

*In[•]:=*
$$ETM = (1/Anum) \sum_{i=1}^{Anum} ETk[\![i]\!]$$

*Out[•]=*

0.00480601

*In[•]:=*
$$gsET = \left(\frac{dXM}{ETM} - \frac{\delta}{cD}\right)\text{\textasciicircum}-1$$

*Out[•]=*

0.581984

*In[•]:=* **gsu – gsET**

*Out[•]=*

0.0180236

#### Check that calculation of gs from E and dX at areole level unbiased

*In[•]:=* **gsETk = Table[0, Anum];**

*In[•]:=*
$$Do\left[gsETk[\![i]\!] = \left(\frac{dXk[\![i]\!]}{ETk[\![i]\!]} - \frac{\delta}{cD}\right)\text{\textasciicircum}-1, \{i, 1, Anum\}\right]$$

*In[•]:=* **gsETk;**

*In[•]:=*
$$gsETkM = (1/Anum) \sum_{i=1}^{Anum} gsETk[\![i]\!]$$

*Out[•]=*

0.600007

*In[•]:=*

```
gsETkMErr = (gsETkM - gsu) / gsu
```

*Out[•]=*

$-3.7007 \times 10^{-16}$

#### EB plots of VPD and Temperature across areoles

*In[•]:=*

```
pvpd = ListPlot[VPDk, PlotStyle → clist〚State〛]
```

*Out[•]=*

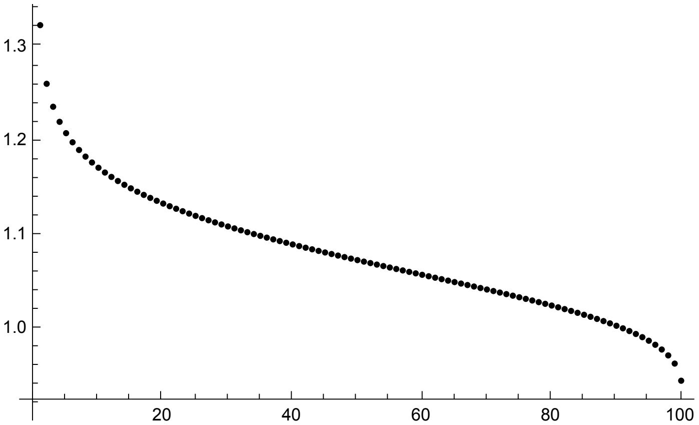


*In[•]:=*

```
pTk = ListPlot[Tk - 273.15, PlotStyle → clist〚State〛]
```

*Out[•]=*

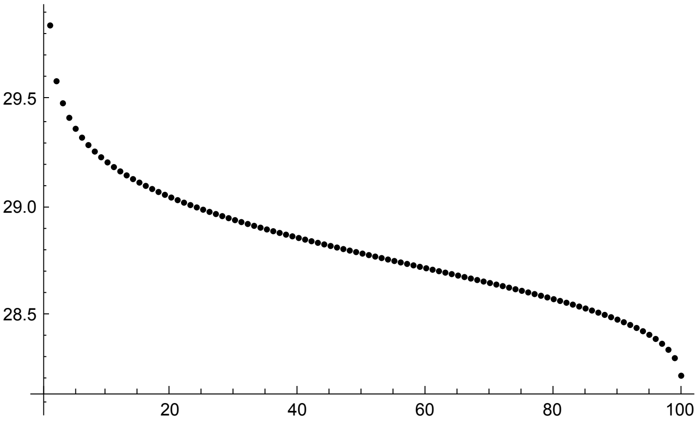


### Find Ohmic Equivalent terms as observed by gas exchange (assuming here than ct, ctk=0 so all fluxes over upper surface only.)

*In[•]:=*

```
AkGT = Total[Aktot];
(* Gas ex measures total CO2 flux into leaf: for some experiments lower
   is net zero aso thia represents total CO2 into upper surface *)
```

##### Ohmic model ci,u based on observed upper surface gx (AkGT, gsET)

```
In[•]:= Ocui = cu - 1.6 AkGT / gsET /. cu → calist〚8〛
Out[•]=
        0.000332543
```

#### Areole (true) ci measures and aggregates (mean across areoles ))

```
In[•]:= ciukM = Total[ciUk] / Anum;

In[•]:= cilkM = Total[ciLk] / Anum;

In[•]:= McckM = Total[cckM] / Anum ;(* mean of cc's across areoles *)

In[•]:= McikM = Total[cikM] / Anum; (* mean of average ci's across areoles *)

In[•]:= dcikM = Total[dcik] / Anum; (* average dci across all areoles *)

In[•]:= Mgmk = AkGT / (McikM - McckM)
Out[•]=
        0.2

In[•]:= Mgiasck = AkGT / (3 (ciukM - McikM))
Out[•]=
        1.57031

In[•]:= MgmkErr = (gm - Mgmk) / gm;
        MgiasckErr = (giasc - Mgiasck) / giasc;
```

##### Inverse modeling of Ohmic avg ci, ciu, cc from true FM fed A averaged across leaf surface and true gm, giasc compared to areole mean quantities:<br>Expected to hold for all sims (Check) as products of areole specific properties with constants (gm, giasc) should be well-behaved.

```
In[•]:= MccAv = cc /. FindRoot[AkGT == Av, {cc, McckM}]
Out[•]=
        0.000202504

In[•]:= MciAv = MccAv + AkGT / gm
Out[•]=
        0.000325188

In[•]:= MciAVErr = 100 (McikM - MciAv) / McikM
Out[•]=
        0.052855
```

```
In[•]:= MciuAv = MciAv + AkGT / (3 giasc)
Out[•]=
        0.000330396

In[•]:= MciuAvErr = 100 (ciukM - MciuAv) / ciukM
Out[•]=
        0.0520222
```

##### Ohmic gm inference based on current observed gias,c AkGT and inverted FM to get Ohmic cc (MccAv)

```
In[•]:= Ogm = AkGT / (Ocui - MccAv)
Out[•]=
        0.188687
```

##### Ohmic errors relative to true areole means: This comparison is valid if areole means behave well above

```
In[•]:= ciUErr = 100 (ciukM - Ocui) / ciukM
           (* Percent error of upper ci calculated gas ex vs true areole mean value *)
Out[•]=
        -0.597456

In[•]:= gsuErr = 100 (gsu - (1.6 AkGT / (cu - MciuAv))) / gsu /.
          cu → calist〚8〛 (* Percent error in GX Ob gsET relative to corrected
            value that gives Fm expected value of ci in OHmic calculation. *)
Out[•]=
        5.99579

In[•]:= gsErr = 100 (gsET - gsu) / gsu (* Error in apparent gsET vs true gsu *)
Out[•]=
        -3.00389

In[•]:= OgmErr = 100 (gm - Ogm) / gm
Out[•]=
        5.65632
```

#### Plot A/ci results

```
In[•]:= fmcc = 10^-6 Table[10 i, {i, 1, 40}];

In[•]:= fmA = Av /. cc → fmcc;

In[•]:= fmAcc = Transpose[{fmcc, fmA}];
        fmAccP = ListPlot[fmAcc, PlotStyle → Black, Joined → True];
        (* True Farquhar model A/ci relation at areole scale *)
```

```
In[•]:= OcuiP = ListPlot[{{Ocui, AkGT}}, PlotStyle → Blue]; (* gas x cui *)

In[•]:= McckMP = ListPlot[{{McckM, AkGT}}, PlotStyle → Green];
        (* Measured A vs actual mean areole average ci*)

In[•]:= MccAvP = ListPlot[{{MccAv, AkGT}}, PlotStyle → Black];
        (* Measured A vs FM Av inverse cc*)

In[•]:= Show[McckMP, MccAvP] (*Black dot should cover green dot*)
Out[•]=
```

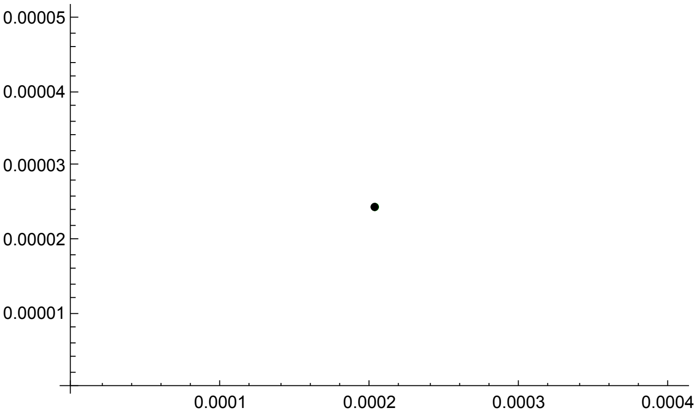


```
In[•]:= Show[fmAccP, OcuiP, MccAvP] (* Black is Fm cc, Blue dot is GX value ciu *)
Out[•]=
```

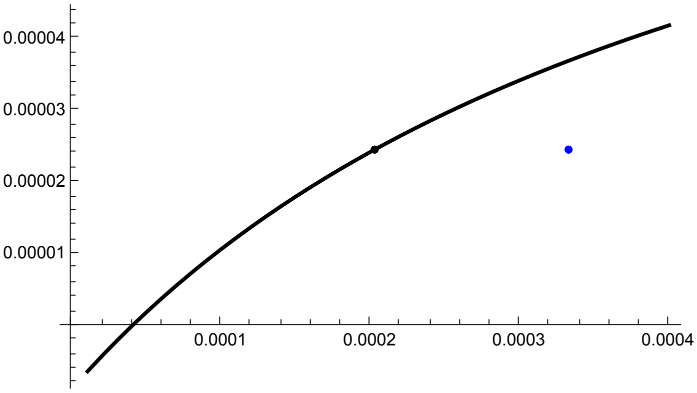


#### Scaled A/ci curves at areole scale: ‘acik’ is areole avg ci and A from solution so should follow FM; aciUk is ciU vs sum of upper and lower fluxes (should be equal to Aksol).

```
In[•]:= Acik = Transpose[{10^6 cikM, 10^6 Aksol}];
        AciUk = Transpose[{10^6 ciUk, 10^6 Anum Aktot}];
        AUciUk = Transpose[{10^6 ciUk, 10^6 Anum AUksol}];

In[•]:= AcikP = ListPlot[Acik, PlotStyle → {Red, Thick}];

In[•]:= AciUkP = ListPlot[AciUk, PlotStyle → {Blue, Thick}];
```

```
In[•]:= AUciUkP = ListPlot[AUciUk, PlotStyle → {Magenta, Thick}];

In[•]:= scfmAci = Transpose[{10^6 fmcc, 10^6 fmA}];
        scfmAciP = ListPlot[scfmAci, PlotStyle → {Black, Thick}, Joined → True];
        (* True Farquhar model A/ci relation at areole scale *)

In[•]:= scOcuiP = ListPlot[{{10^6 Ocui, 10^6 AkGT}},
           PlotStyle → Blue, PlotMarkers → "OpenMarkers"]; (* gas x cui *)

In[•]:= Show[scfmAciP, AUciUkP, AciUkP, AcikP, scOcuiP, PlotRange → All, AxesOrigin → {0, 0},
         AxesStyle → Directive[Black, 28], ImageSize → 600, AspectRatio → 1]

Out[•]=
```

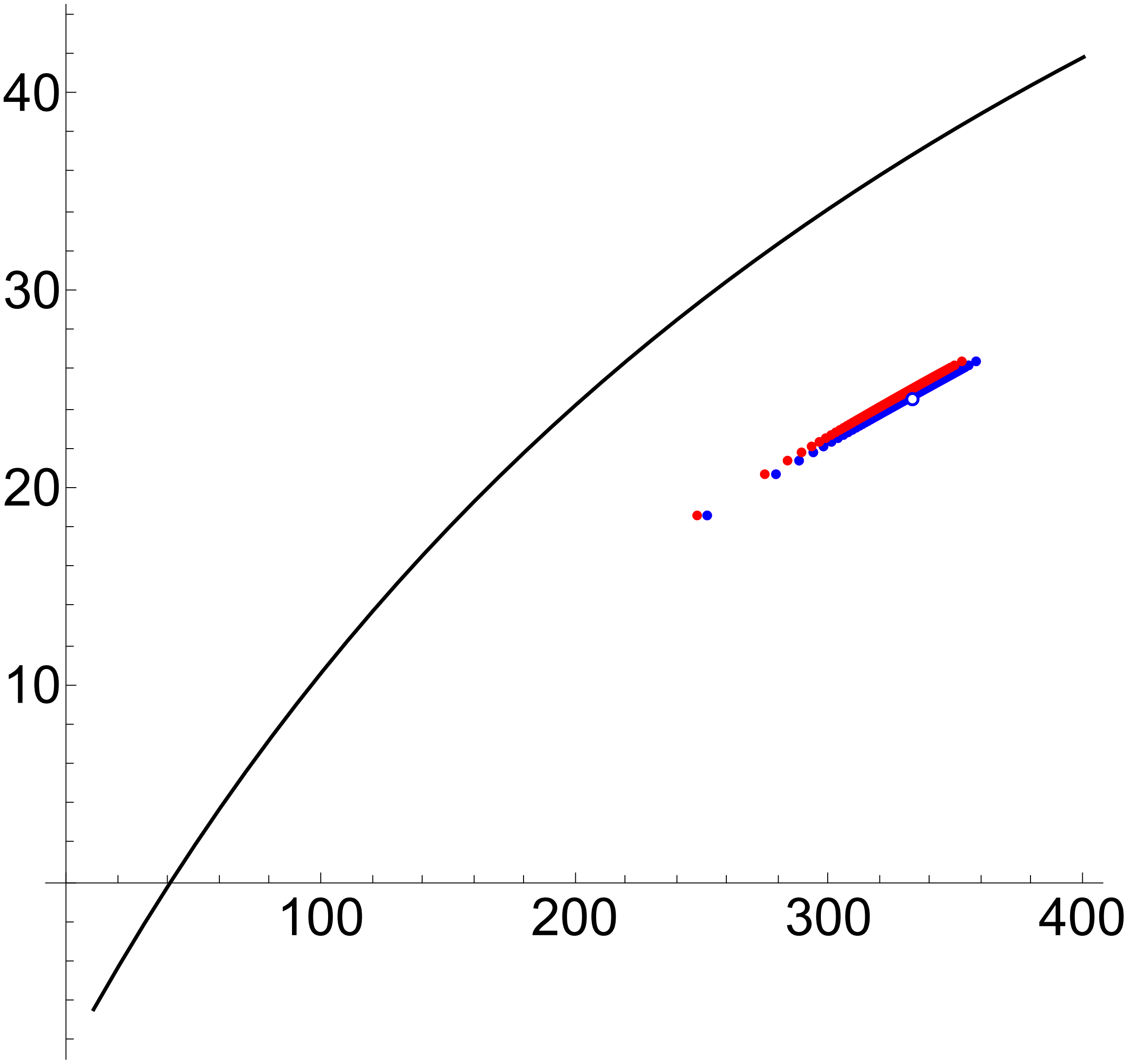



#### Build A Ociu curve from all solutions

```
In[•]:= sol〚1〛;
```

*In[•]:=*

```
AllOcui = Table[0, Length[calist]];

AllAkGT = Table[0, Length[calist]];
```

*In[•]:=*

```
Do[ca = calist〚j〛;
  Aksol = Ak /. sol〚j〛 /. cu → calist〚j〛;
  fcsol = fc /. sol〚j〛 /. cu → calist〚j〛;
  ciUk = fcsol /. z → 0 /. cu → calist〚j〛;
  ciLk = fcsol /. z → L /. cu → calist〚j〛;
  clow = cl /. sol〚j〛 /. cu → calist〚j〛;
  AkGT = Total[Aksol] / Anum;
  Ocui = cu - 1.6 AkGT / (gsET) (* Ohmic upper ci*) /. cu → calist〚j〛;
  AllOcui〚j〛 = Ocui;
  AllAkGT〚j〛 = AkGT;
  OAciu = Transpose[{AllOcui, AllAkGT}], {j, 1, Length[calist]}];
```

*In[•]:=*

```
OAciuP = ListPlot[OAciu, PlotStyle → Blue, Joined → True];
(* State 1 ref curve gasx cui *)
```

Black line is Farquhar model and areole scale true relation, Red is gas ex A/ci based on Ohmic ci_avg using Ogiasc, Blue is Ohmic A/ciu.

*In[•]:=*

```
Show[OAciuP, fmAccP, PlotRange → All]
```

*Out[•]=*

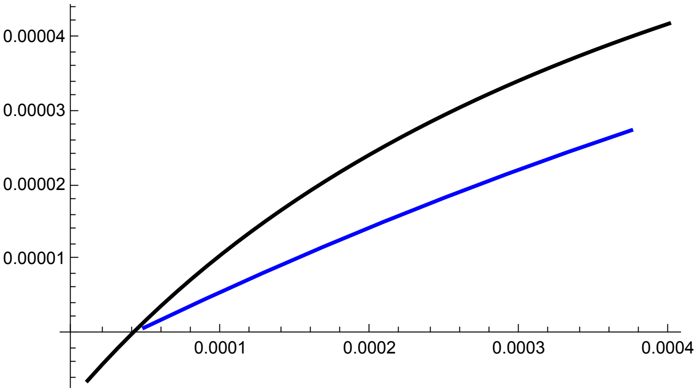


*In[•]:=*

```
Egs = gsu;
```

*In[•]:=*

#### Accumulate Plots: avgciAciP and ciAciP are state 1 ref curves

*In[•]:=*

```
ToExpression["OAciuP" <> ToString[Evaluate[State]] <> " = OAciuP "];
(* Aciu curve from state of choice BLUE *)
ToExpression["fmAccP" <> ToString[Evaluate[State]] <> " = fmAccP "];
(* Aci curve Farquhar model for kth areole ci, BLACK *)
ToExpression["OcuiP" <> ToString[Evaluate[State]] <> " = OcuiP "];
(*Point data: A vs  Ohmic (gas ex) upper  ci, BLUE *)
ToExpression["McckMP" <> ToString[Evaluate[State]] <> " = McckMP "];
(*Point data: A vs true mean areole avg ci, GREEN *)
ToExpression["MccAvP" <> ToString[Evaluate[State]] <> " = MccAvP "];
(*Point data: A vs FM Av inverse ci, BLACK *)
ToExpression["p" <> ToString[Evaluate[State]] <> " = p "];
(* Upper pdf distribution gs *)
ToExpression["pd" <> ToString[Evaluate[State]] <> " = pd "];
(* Lower pdf distribution gs *)
ToExpression["pu" <> ToString[Evaluate[State]] <> " = pu "];
(* Upper areole distribution gs *)
ToExpression["pl" <> ToString[Evaluate[State]] <> " = pl "];
(* Lower areole distribution gs *)
ToExpression["pT" <> ToString[Evaluate[State]] <> " = pT "];
ToExpression["pvpd" <> ToString[Evaluate[State]] <> " = pvpd "];
ToExpression["pTk" <> ToString[Evaluate[State]] <> " = pTk "];
```

##### Accumulate Data

*In[●]:=*

```
ToExpression["gmd" <> ToString[Evaluate[State]] <> " = gmd "];
ToExpression["ɣtd" <> ToString[Evaluate[State]] <> " = ɣtd "];
ToExpression["AkGT" <> ToString[Evaluate[State]] <> " = AkGT "];
ToExpression["Egs" <> ToString[Evaluate[State]] <> " = Egs "];
ToExpression["gsET" <> ToString[Evaluate[State]] <> " = gsET "];
ToExpression["VPDM" <> ToString[Evaluate[State]] <> " = VPDM "];
ToExpression["LFA" <> ToString[Evaluate[State]] <> " = LFA "];
ToExpression["LFAErr" <> ToString[Evaluate[State]] <> " = LFAErr "];
ToExpression["ciUErr" <> ToString[Evaluate[State]] <> " = ciUErr "];
ToExpression["gsuErr" <> ToString[Evaluate[State]] <> " = gsuErr "];
ToExpression["NRMSEU" <> ToString[Evaluate[State]] <> " = NRMSEU "];
ToExpression["RMSEU" <> ToString[Evaluate[State]] <> " = RMSEU "];
ToExpression["OgmErr" <> ToString[Evaluate[State]] <> " = OgmErr "];
ToExpression["MgmkErr" <> ToString[Evaluate[State]] <> " = MgmkErr "];
ToExpression["MgiasckErr" <> ToString[Evaluate[State]] <> " = MgiasckErr"];
ToExpression["gsuErr" <> ToString[Evaluate[State]] <> " = gsuErr"];
ToExpression["gsErr" <> ToString[Evaluate[State]] <> " = gsErr"];
```

### 2. Create bimodal distribution of stomatal conductances as function of instances on y axis

##### Specify upper and lower gs distributions (normalized to leaf area), alignment (1,0), and # of areoles for discretization (Anum)

*In[●]:=*

```
State = 2;
align = alignlist〚State〛;
(* set alighment to 1 for upper low matched to lower low gs,
or 0 for upper low matched to lower high gs *)
(* number of areoles *)
```

*In[●]:=*

```
ToExpression["ɣu=" <> "Dsu" <> ToString[Evaluate[State]]]
```

*Out[●]=*

$$1.32981\, e^{-22.2222\,(-0.7+x)^2} + 1.32981\, e^{-22.2222\,(-0.5+x)^2}$$

*In[●]:=*

```
ToExpression["ɣl=" <> "Dsl" <> ToString[Evaluate[State]]]
```

*Out[●]=*

$$2.65962\, e^{-22.2222\,(-0.6+x)^2}$$

##### Find normalization condition: Laisk eq 4 such that y axis is proportion of all

#### stomata/leaf area characterized by that conductance value given by the x axis

*In[•]:=*
$$\mathbf{norm = Re\left[\int_0^\infty \gamma u \, dx\right]}$$

*Out[•]=*

0.999785

*In[•]:=*
$$\mathbf{\gamma un = \gamma u / norm}$$

*Out[•]=*

$$1.00022 \left(1.32981 \, e^{-22.2222 \, (-0.7+x)^2} + 1.32981 \, e^{-22.2222 \, (-0.5+x)^2}\right)$$

*In[•]:=*
$$\mathbf{Re\left[\int_0^\infty \gamma un \, dx\right]}$$

*Out[•]=*

1.

*In[•]:=*
```
p = Plot[γun, {x, 0, xrange}, PlotRange → All, PlotStyle → {clist〚State〛, Thick}]
```

*Out[•]=*

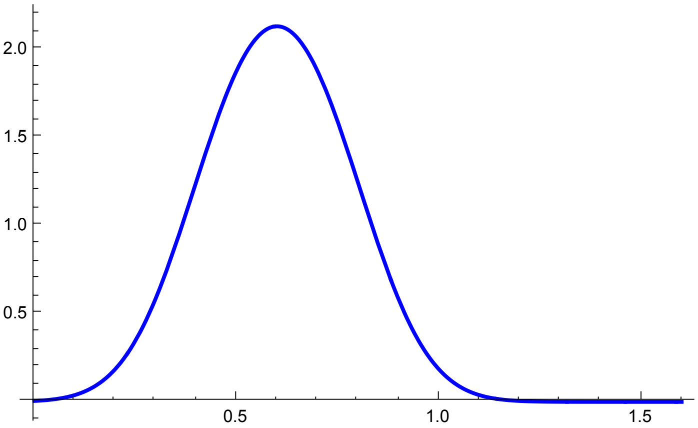


#### What is the mean values of this distribution of conductances?

*In[•]:=*
$$\mathbf{gsu = Re\left[\int_0^\infty \gamma un \, x \, dx\right]}$$

*Out[•]=*

0.600138

#### Try to discretize gs; first find the bounding gs values from low to high that describe equal fractions of leaf area

*In[•]:=*
```
Clear[y]
```

*In[•]:=*
```
gint = Table[0, Anum];
```

*In[•]:=*
```
areole = Table[0, Anum];
```

*In[●]:=*

```
Do[sol = NSolve[∫_0^y γun ⅆx == i / Anum, y, Reals];
 areole〚i〛 = i / Anum - (i - 1) / Anum;
 y = y /. sol;
 gint〚i〛 = y〚1〛;
 Clear[y], {i, 1, Anum - 1}]
```

*In[●]:=*

```
SolL = NSolve[∫_0^y γun ⅆx == .99999, y, Reals]
```

*Out[●]=*

```
{{y → 1.31618}}
```

*In[●]:=*

```
yL = y /. SolL
```

*Out[●]=*

```
{1.31618}
```

*In[●]:=*

```
gint〚Anum〛 = yL〚1〛
```

*Out[●]=*

```
1.31618
```

##### Find the average value of gs for each of these intervals and add cuticular conductance in parallel

*In[●]:=*

```
gdisc = Table[0, Length[gint]];
```

*In[●]:=*

```
gdisc〚1〛 = ctk + Re[∫_0^(gint〚1〛) γun x ⅆx]
```

*Out[●]=*

```
0.00141145
```

*In[●]:=*

```
Do[gdisc〚i〛 = ctk + Re[∫_(gint〚i-1〛)^(gint〚i〛) γun x ⅆx], {i, 2, Anum}]
```

##### gdisc are the average conductances for each equal area patch of areole (1/L): sum them up to find the global average (equal weights add to 1)

*In[●]:=*

$$\sum_{i=1}^{\text{Anum}} \text{gdisc}[\![i]\!]$$

*Out[●]=*

```
0.600124
```

---

#### Lower surface

##### Try to discretize gs; first find the bounding gs values from low to high that describe equal fractions of leaf area

```
In[•]:= Clear[y]

In[•]:= gintl = Table[ctk, Anum];

In[•]:= areole = Table[0, Anum];
```

##### Find the average value of gs for each of these intervals

```
In[•]:= gdiscl = Table[ctk, Length[gint]];
```

##### gdisc are the average conductances for each equal area patch of areole (1/L): sum them up to find the global average (equal weights add to 1)

In[•]:= $$\text{gsu} = \sum_{i=1}^{\text{Anum}} \text{gdisc}[\![i]\!] \; ;$$

In[•]:= $$\text{gsl} = \sum_{i=1}^{\text{Anum}} \text{gdiscl}[\![i]\!]$$

```
Out[•]=
        0.
```

##### Plot areole by areole conductances: upper, lower total (in parallel for CO2 uptake, not inert gas transport)

```
In[•]:= pu = ListPlot[Anum * gdisc, PlotStyle → clist〚State〛];

In[•]:= pl = ListPlot[Anum * gdiscl, PlotStyle → clist〚State〛];

In[•]:= gdiscT = Table[0, Anum];

In[•]:= Do[gdiscT〚i〛 = Anum (gdisc〚i〛 + gdiscl〚i〛), {i, 1, Anum}]

In[•]:= pT = ListPlot[gdiscT, PlotStyle → clist〚State〛];
```

##### Describe normalized dispersion of areole conductances around mean for upper surface

```
In[•]:= sqergsu = Table[0, Anum];

In[•]:= Do[sqergsu〚i〛 = (Anum gdisc〚i〛 - gsu)^2, {i, 1, Anum}]

In[•]:= RMSEU = Sqrt[Total[sqergsu] / Anum];

In[•]:= NRMSEU = RMSEU / gsu;
```

---

### Calculations of areole by areole

As vcmax is scaled to whole leaf, need to solve each areole as if it were a whole leaf: gs is re-normalized to whole leaf by Anum, and when totaling Ak to find gas exchange observed value (whole leaf) divide total by Anum.

Declare variables

```
In[•]:= Ak = Table[Symbol["A" <> ToString[i]], {i, Anum}];

In[•]:= Avk = Table[0, Length[Anum]];

In[•]:= solk = Table[0, Anum];
        ciUk = Table[0, Anum];
        ciLk = Table[0, Anum];
        AUk = Table[0, Anum];
        ALk = Table[0, Anum];
        At = Table[Atot, Length[Ak]];
        Aktot = Table[0, Anum];
        lowA = Table[0, Anum];
        highA = Table[0, Anum];
        avgc = Table[0, Anum];
        cck = Table[0, Anum];
        fc = Table[0, Anum];
        sol = Table[0, Length[calist]]

Out[•]=
        {0, 0, 0, 0, 0, 0, 0, 0, 0}
```

Create a table of areole solutions to be solved for individual Aks and cl given stomatal distributions and cu.

```
In[•]:= Do[fc〚i〛 = c[Anum gdisc〚i〛, Anum gdiscl〚i〛, Ak〚i〛], {i, 1, Anum}]
        (* At this point Ak is a list of variables A1,A2...A100 *)

In[•]:= fc;
```

Find expressions (using true conductances) for avg ci and cc,k to feed into Farquhar model to find areole specific A (Ak)

In[•]:= $\text{avgc} = \frac{1}{L} \int_0^L \text{fc} \, dz;$

```
In[•]:= cck = avgc - Ak / gm;
```

#### Find expressions for fluxes of CO2 from each areole as functions of Ak and cl

In[•]:= $\text{lowA} = -\dfrac{\phi\ \text{cD}}{1.6\ \tau}\ \partial_z\ \text{fc}\ /.\ z \to L;$

In[•]:= $\text{highA} = -\dfrac{\phi\ \text{cD}}{1.6\ \tau}\ \partial_z\ \text{fc}\ /.\ z \to 0;$

#### Find expressions for Farquhar model A for each areole Avk from avg ci expressions as functions of Ak and cl and start equation list with constraint all lower fluxes sum to zero

```
In[•]:= Avk = Av /. cc → cck;

In[•]:= EQlist = Table[0, Anum + 1];

In[•]:= EQlist〚1〛 = cl == cu;

In[•]:= EQlist;
```

#### Add equalities between Farquhar model total assimilation per areole ‘Avk’ and total flux across upper and lower surfaces ‘highA-lowA’ (note sign convention: lower out is positive)

```
In[•]:= Do[ EQlist〚i + 1〛 = Avk〚i〛 == highA〚i〛 - lowA〚i〛, {i, 1, Anum}]
        seeds = Table[0, Anum + 1];

In[•]:= seeds〚1〛 = Transpose[{cl, cu}];

In[•]:= Aseed = Transpose[{Ak, At}];

In[•]:= Do[seeds〚i + 1〛 = Aseed〚i〛, {i, 1, Anum}];
```

#### Find solution to system for areole specific Ak and cu.<br>Loop through all ca values for A/ci curve, setting cu to ca and then solving system and building table of solutions for each ca.

```
In[•]:= seeds;

In[•]:= Do[ca = calist〚j〛;
         EQlistcu = EQlist /. cu → calist〚j〛;
         seedscu = seeds /. cu → calist〚j〛;
         sol〚j〛 = FindRoot[EQlistcu, seedscu,  MaxIterations → 200], {j, 1, Length[calist]}]
```

##### Pull out particular solutions at ca=400 ‘calist[[8]]’ for all areole assimilation rates ‘Ak’ and and all areole ci gradients ‘fc.’

```
In[•]:= Aksol = Ak /. sol〚8〛 /. cu → calist〚8〛;

In[•]:= fcsol = fc /. sol〚8〛 /. cu → calist〚8〛;
```

##### Find upper and lower ci cl

```
In[•]:= ciUk = fcsol /. z → 0 /. cu → calist〚8〛;

In[•]:= ciLk = fcsol /. z → L /. cu → calist〚8〛;

In[•]:= clow = cl /. sol〚8〛 /. cu → calist〚8〛;

In[•]:= dcik = (ciUk - ciLk); (* dci for each areole *)
```

##### Find areole scale fluxes (pos is inward: sum for each leaf surface and add for total A) from cu=400 sol

```
In[•]:= Do[AUk〚i〛 = gdisc〚i〛/1.6 (cu - ciUk〚i〛), {i, 1, Anum}]

In[•]:= Do[ALk〚i〛 = gdiscl〚i〛/1.6 (clow - ciLk〚i〛), {i, 1, Anum}]

In[•]:= Do[Aktot〚i〛 = AUk〚i〛 + ALk〚i〛 /. cu → calist〚8〛, {i, 1, Anum}]
```

#### Check solution conserves CO2

##### Find average ci and cc in each individual areole

```
In[•]:= cikM = avgc /. sol〚8〛 /. cu → calist〚8〛;
        cckM = cikM - Aksol / gm;
```

##### Find A for each areole based on avg cc and Av Farquhar model (should match Ak as used avg cc to drive areole model)

```
In[•]:= AvkMcc = 10^6 Av /. cc → cckM /. cu → calist〚8〛; (* areole scale Farquhar model *)
```

##### Find totals at leaf level for different representations of total A

```
In[•]:= 10^6 Total[Aksol] / Anum (* Areole  solutions for Ak *)

Out[•]=
        24.4023
```

```
In[•]:= 10^6 Total[Aktot] (* Sum upper and lower CO2 fluxes for each areole *)
Out[•]=
        24.4023

In[•]:= Total[AvkMcc] / Anum
         (* Areole scale Farquahr model mean, should be exactly Aktot *)
Out[•]=
        24.4023

In[•]:= 10^6 Av /. cc → Total[cckM] / Anum
           (* Farquhar model inverted at leaf scale based on average areole mean ci *)
Out[•]=
        24.436
```

#### Check upper and lower individual areole fluxes of CO2:

```
In[•]:= AUksol = Table[0, Anum];
        ALksol = Table[0, Anum];
        Do[AUksol〚i〛 = gdisc〚i〛/1.6 (cu - ciUk〚i〛) /. cu → calist〚8〛, {i, 1, Anum}];
        Do[ALksol〚i〛 = gdiscl〚i〛/1.6 (clow - ciLk〚i〛), {i, 1, Anum}];
        AUksol 10^6 Anum;
        ALksol 10^6 Anum;
        (AUksol + ALksol) 10^6 Anum;
        Total[ALksol] (* Expected value zero *)

Out[•]=
        0.
```

#### Energy balance at areole scale: simple balance of dominant terms: absorbed radiation, sensible and latent heat: RN=H+$\lambda$E. As the areole heats up, driving force increases but so does H, leading to inhomogenous Ek.

```
In[•]:= ETk = Table[0, Anum];

In[•]:= dXk = Table[0, Anum];
        VPDk = Table[0, Anum];
        Tk = Table[0, Anum];
        RNk = Table[RN, Anum]; (* solving energy balance on leaf area basis *)

In[•]:= H = Table[0, Anum];
```

*In[•]:=*

```
Do[Tk〚i〛 = Tl /. FindRoot[
    RNk〚i〛 ⩵ (λ (1 / (Anum gdisc〚i〛) + δ / cD) ^ -1) (χ[1, Tl] - χa) + 2 kvh / δ (Tl - Ta),
    {Tl, Ta}, MaxIterations → 200], {i, 1, Anum}]
```

*In[•]:=*

```
Tk - 273.15
```

*Out[•]=*

```
{30.0954, 29.7885, 29.6626, 29.5792, 29.5162, 29.4652, 29.4222, 29.3848, 29.3517,
 29.3219, 29.2948, 29.2698, 29.2466, 29.2249, 29.2046, 29.1854, 29.1671,
 29.1498, 29.1332, 29.1173, 29.102, 29.0873, 29.0731, 29.0593, 29.046, 29.0331,
 29.0205, 29.0083, 28.9963, 28.9847, 28.9733, 28.9621, 28.9512, 28.9405, 28.93,
 28.9196, 28.9095, 28.8995, 28.8896, 28.8799, 28.8704, 28.8609, 28.8516,
 28.8424, 28.8332, 28.8242, 28.8153, 28.8064, 28.7976, 28.7889, 28.7803,
 28.7717, 28.7632, 28.7547, 28.7463, 28.7379, 28.7295, 28.7212, 28.7128,
 28.7046, 28.6963, 28.688, 28.6797, 28.6715, 28.6632, 28.6549, 28.6466, 28.6383,
 28.6299, 28.6215, 28.6131, 28.6046, 28.596, 28.5874, 28.5787, 28.5699,
 28.5609, 28.5519, 28.5428, 28.5334, 28.524, 28.5143, 28.5044, 28.4943,
 28.4839, 28.4733, 28.4622, 28.4507, 28.4388, 28.4263, 28.4131, 28.3991,
 28.3841, 28.3678, 28.3498, 28.3296, 28.3059, 28.2768, 28.237, 28.1548}
```

*In[•]:=*

```
Ta - 273.15
```

*Out[•]=*

```
28.31
```

*In[•]:=*

```
Do[dXk〚i〛 = (χ[1, Tk〚i〛] - χa), {i, 1, Anum}];
```

*In[•]:=*

```
dXk
```

*Out[•]=*

```
{0.0136604, 0.0129207, 0.0126206, 0.0124229, 0.0122741, 0.012154, 0.0120529,
 0.0119654, 0.0118879, 0.0118183, 0.0117549, 0.0116967, 0.0116428,
 0.0115924, 0.0115451, 0.0115005, 0.0114582, 0.011418, 0.0113797, 0.0113429,
 0.0113076, 0.0112736, 0.0112409, 0.0112092, 0.0111785, 0.0111488, 0.0111199,
 0.0110917, 0.0110643, 0.0110375, 0.0110114, 0.0109858, 0.0109608, 0.0109363,
 0.0109122, 0.0108886, 0.0108654, 0.0108425, 0.01082, 0.0107979, 0.010776,
 0.0107545, 0.0107332, 0.0107122, 0.0106914, 0.0106709, 0.0106506, 0.0106304,
 0.0106105, 0.0105907, 0.010571, 0.0105515, 0.0105322, 0.0105129, 0.0104938,
 0.0104748, 0.0104558, 0.0104369, 0.0104181, 0.0103994, 0.0103807, 0.010362,
 0.0103433, 0.0103246, 0.0103059, 0.0102872, 0.0102685, 0.0102497, 0.0102309,
 0.0102119, 0.0101929, 0.0101738, 0.0101545, 0.0101351, 0.0101155, 0.0100957,
 0.0100757, 0.0100554, 0.0100349, 0.010014, 0.00999279, 0.00997115,
 0.00994904, 0.00992641, 0.00990318, 0.00987927, 0.00985458, 0.00982898,
 0.00980232, 0.00977442, 0.00974504, 0.00971385, 0.00968044, 0.0096442,
 0.00960427, 0.00955927, 0.00950687, 0.00944245, 0.00935429, 0.00917326}
```

*In[•]:=*

```
Do[ETk〚i〛 = dXk〚i〛 ((1 / (Anum gdisc〚i〛) + δ / cD) ^ -1), {i, 1, Anum}]
```

```
In[•]:= ETk;

In[•]:= λE = λ ETk;

In[•]:= Do[H〚i〛 = 2 kvh / δ (Tk〚i〛 - Ta), {i, 1, Anum}]

In[•]:= H;

In[•]:= Do[VPDk〚i〛 = dXk〚i〛 Patm 10^-3, {i, 1, Anum}]
```

In[•]:= $$dXM = (1 / Anum) \sum_{i=1}^{Anum} dXk[[i]]$$

Out[•]=

0.0106979

In[•]:= $$VPDM = (1 / Anum) \sum_{i=1}^{Anum} VPDk[[i]]$$

Out[•]=

1.08369

In[•]:= $$ETM = (1 / Anum) \sum_{i=1}^{Anum} ETk[[i]]$$

Out[•]=

0.00477047

In[•]:= $$gsET = \left(\frac{dXM}{ETM} - \frac{\delta}{cD}\right)\wedge -1$$

Out[•]=

0.573882

```
In[•]:= gsu - gsET
```

Out[•]=

0.026242

#### Check that calculation of gs from E and dX at areole level unbiased

```
In[•]:= gsETk = Table[0, Anum];
```

In[•]:= $$Do\left[gsETk[[i]] = \left(\frac{dXk[[i]]}{ETk[[i]]} - \frac{\delta}{cD}\right)\wedge -1, \{i, 1, Anum\}\right]$$

```
In[•]:= gsETk;
```

In[•]:= $$gsETkM = (1 / Anum) \sum_{i=1}^{Anum} gsETk[[i]]$$

Out[•]=

0.600124

*In[•]:=*

```
gsETkMErr = (gsETkM - gsu) / gsu
```

*Out[•]=*

$-7.39996 \times 10^{-16}$

##### EB plots of VPD and Temperature across areoles

*In[•]:=*

```
pvpd = ListPlot[VPDk, PlotStyle → clist〚State〛]
```

*Out[•]=*

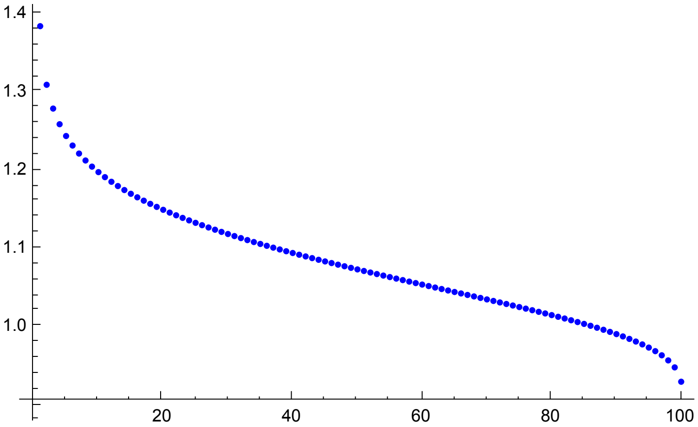


*In[•]:=*

```
pTk = ListPlot[Tk - 273.15, PlotStyle → clist〚State〛]
```

*Out[•]=*

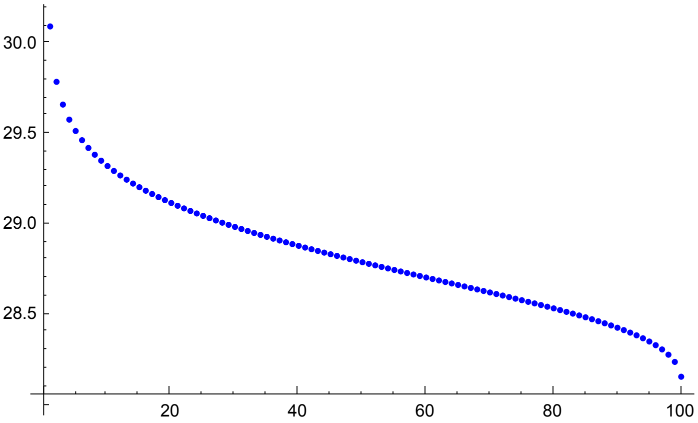


#### Find Ohmic Equivalent terms as observed by gas exchange (assuming here than ct, ctk=0 so all fluxes over upper surface only.)

*In[•]:=*

```
AkGT = Total[Aktot];
(* Gas ex measures total CO2 flux into leaf: for some experiments lower
   is net zero aso thia represents total CO2 into upper surface *)
```

##### Ohmic model ci,u based on observed upper surface gx (AkGT, gsET)

```
In[•]:= Ocui = cu - 1.6 AkGT / gsET /. cu → calist〚8〛
Out[•]=
        0.000331966
```

#### Areole (true) ci measures and aggregates (mean across areoles ))

```
In[•]:= ciukM = Total[ciUk] / Anum;

In[•]:= cilkM = Total[ciLk] / Anum;

In[•]:= McckM = Total[cckM] / Anum ;(* mean of cc's across areoles *)

In[•]:= McikM = Total[cikM] / Anum; (* mean of average ci's across areoles *)

In[•]:= dcikM = Total[dcik] / Anum; (* average dci across all areoles *)

In[•]:= Mgmk = AkGT / (McikM - McckM)
Out[•]=
        0.2

In[•]:= Mgiasck = AkGT / (3 (ciukM - McikM))
Out[•]=
        1.57031

In[•]:= MgmkErr = (gm - Mgmk) / gm;
        MgiasckErr = (giasc - Mgiasck) / giasc;
```

##### Inverse modeling of Ohmic avg ci, ciu, cc from true FM fed A averaged across leaf surface and true gm, giasc compared to areole mean quantities: Expected to hold for all sims (Check) as products of areole specific properties with constants (gm, giasc) should be well-behaved.

```
In[•]:= MccAv = cc /. FindRoot[AkGT == Av, {cc, McckM}]
Out[•]=
        0.000201326

In[•]:= MciAv = MccAv + AkGT / gm
Out[•]=
        0.000323337

In[•]:= MciAVErr = 100 (McikM - MciAv) / McikM
Out[•]=
        0.0911995
```

```
In[•]:= MciuAv = MciAv + AkGT / (3 giasc)
Out[•]=
        0.000328517

In[•]:= MciuAvErr = 100 (ciukM - MciuAv) / ciukM
Out[•]=
        0.0897628
```

##### Ohmic gm inference based on current observed gias,c AkGT and inverted FM to get Ohmic cc (MccAv)

```
In[•]:= Ogm = AkGT / (Ocui - MccAv)
Out[•]=
        0.18679
```

##### Ohmic errors relative to true areole means: This comparison is valid if areole means behave well above

```
In[•]:= ciUErr = 100 (ciukM - Ocui) / ciukM
           (* Percent error of upper ci calculated gas ex vs true areole mean value *)
Out[•]=
        -0.959055

In[•]:= gsuErr = 100 (gsu - (1.6 AkGT / (cu - MciuAv))) / gsu /.
          cu → calist〚8〛 (* Percent error in GX Ob gsET relative to corrected
            value that gives Fm expected value of ci in OHmic calculation. *)
Out[•]=
        8.98623

In[•]:= gsErr = 100 (gsET - gsu) / gsu (* Error in apparent gsET vs true gsu *)
Out[•]=
        -4.37276

In[•]:= OgmErr = 100 (gm - Ogm) / gm
Out[•]=
        6.60484
```

#### Plot A/ci results

```
In[•]:= fmcc = 10^-6 Table[10 i, {i, 1, 40}];

In[•]:= fmA = Av /. cc → fmcc;

In[•]:= fmAcc = Transpose[{fmcc, fmA}];
        fmAccP = ListPlot[fmAcc, PlotStyle → Black, Joined → True];
        (* True Farquhar model A/ci relation at areole scale *)
```

```
In[•]:= OcuiP = ListPlot[{{Ocui, AkGT}}, PlotStyle → Blue]; (* gas x cui *)

In[•]:= McckMP = ListPlot[{{McckM, AkGT}}, PlotStyle → Green];
        (* Measured A vs actual mean areole average ci*)

In[•]:= MccAvP = ListPlot[{{MccAv, AkGT}}, PlotStyle → Black];
        (* Measured A vs FM Av inverse cc*)

In[•]:= Show[McckMP, MccAvP] (*Black dot should cover green dot*)

Out[•]=
```

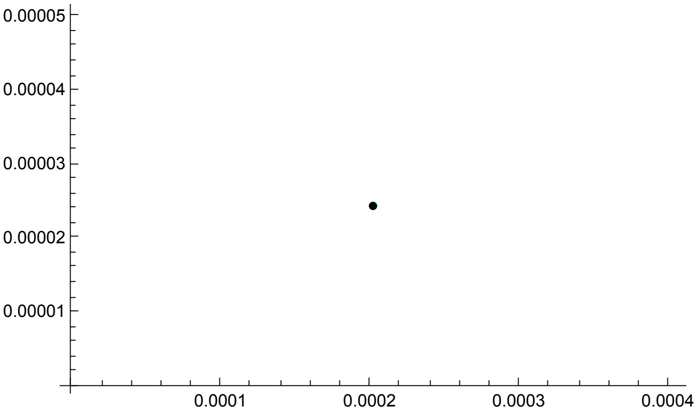


```
In[•]:= Show[fmAccP, OcuiP, MccAvP] (* Black is Fm cc, Blue dot is GX value ciu *)

Out[•]=
```

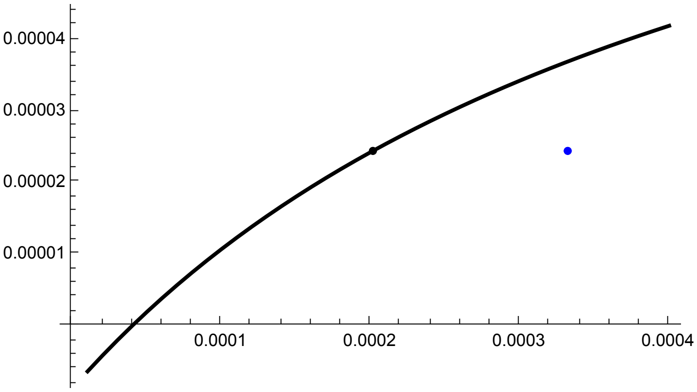


#### Scaled A/ci curves at areole scale: ‘acik’ is areole avg ci and A from solution so should follow FM; aciUk is ciU vs sum of upper and lower fluxes (should be equal to Aksol).

```
In[•]:= Acik = Transpose[{10^6 cikM, 10^6 Aksol}];
        AciUk = Transpose[{10^6 ciUk, 10^6 Anum Aktot}];
        AUciUk = Transpose[{10^6 ciUk, 10^6 Anum AUksol}];

In[•]:= AcikP = ListPlot[Acik, PlotStyle → {Red, Thick}];

In[•]:= AciUkP = ListPlot[AciUk, PlotStyle → {Blue, Thick}];
```

```
In[•]:= AUciUkP = ListPlot[AUciUk, PlotStyle → {Magenta, Thick}];
```

```
In[•]:= scfmAci = Transpose[{10^6 fmcc, 10^6 fmA}];
        scfmAciP = ListPlot[scfmAci, PlotStyle → {Black, Thick}, Joined → True];
        (* True Farquhar model A/ci relation at areole scale *)
```

```
In[•]:= scOcuiP = ListPlot[{{10^6 Ocui, 10^6 AkGT}},
           PlotStyle → Blue, PlotMarkers → "OpenMarkers"]; (* gas x cui *)
```

```
In[•]:= Show[scfmAciP, AUciUkP, AciUkP, AcikP, scOcuiP, PlotRange → All, AxesOrigin → {0, 0},
         AxesStyle → Directive[Black, 28], ImageSize → 600, AspectRatio → 1]
```

```
Out[•]=
```

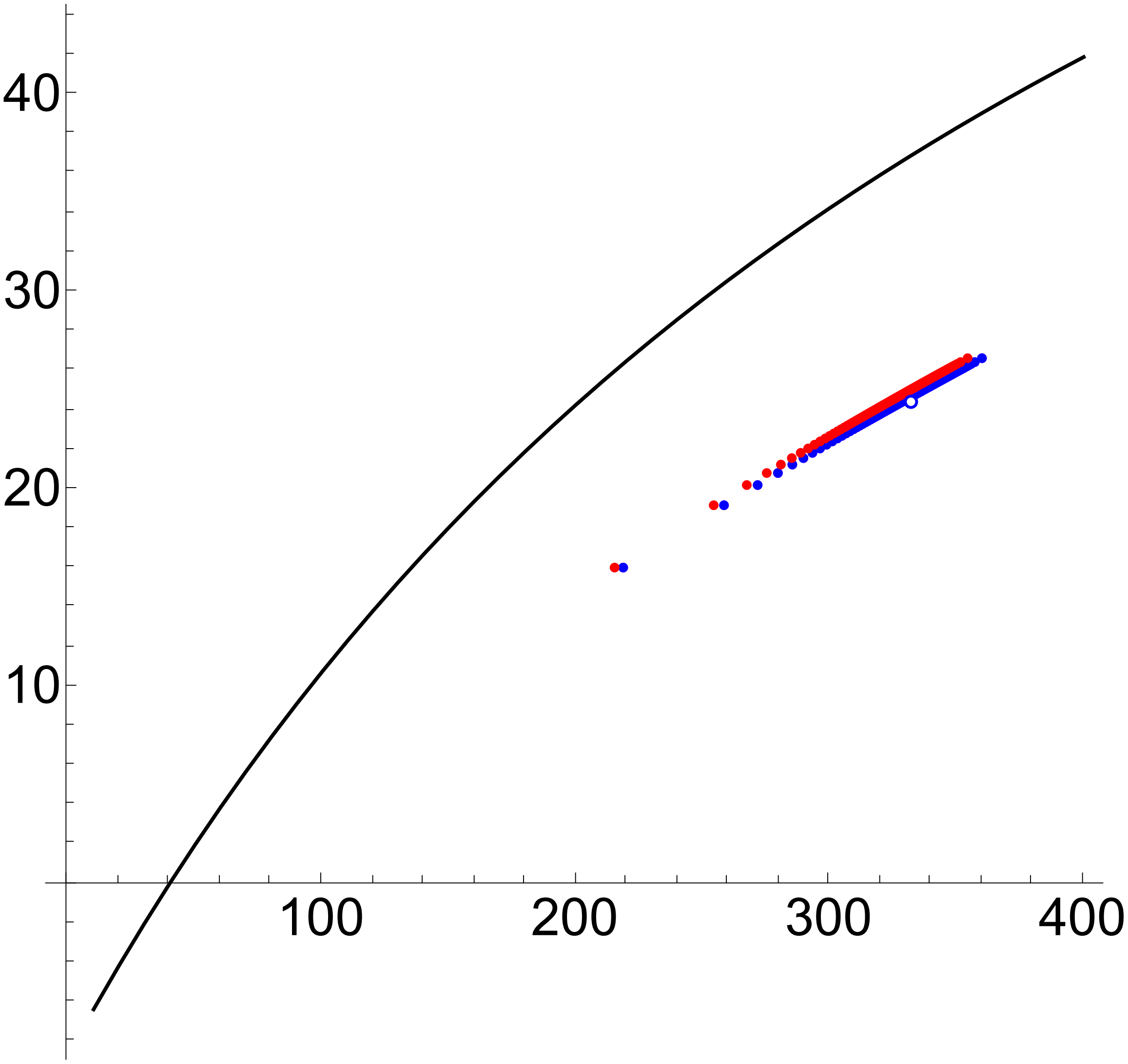



#### Build A Ociu curve from all solutions

```
In[•]:= sol〚1〛;
```

```
In[●]:= AllOcui = Table[0, Length[calist]];

        AllAkGT = Table[0, Length[calist]];
```

```
In[●]:= Do[ca = calist〚j〛;
          Aksol = Ak /. sol〚j〛 /. cu → calist〚j〛;
          fcsol = fc /. sol〚j〛 /. cu → calist〚j〛;
          ciUk = fcsol /. z → 0 /. cu → calist〚j〛;
          ciLk = fcsol /. z → L /. cu → calist〚j〛;
          clow = cl /. sol〚j〛 /. cu → calist〚j〛;
          AkGT = Total[Aksol] / Anum;
          Ocui = cu - 1.6 AkGT / (gsET) (* Ohmic upper ci*) /. cu → calist〚j〛;
          AllOcui〚j〛 = Ocui;
          AllAkGT〚j〛 = AkGT;
          OAciu = Transpose[{AllOcui, AllAkGT}], {j, 1, Length[calist]}];
```

```
In[●]:=
        OAciuP = ListPlot[OAciu, PlotStyle → Blue, Joined → True];
        (* State 1 ref curve gasx cui *)
```

Black line is Farquhar model and areole scale true relation, Red is gas ex A/ci based on Ohmic ci_avg using Ogiasc, Blue is Ohmic A/ciu.

```
In[●]:= Show[OAciuP, fmAccP, PlotRange → All]
```

```
Out[●]=
```

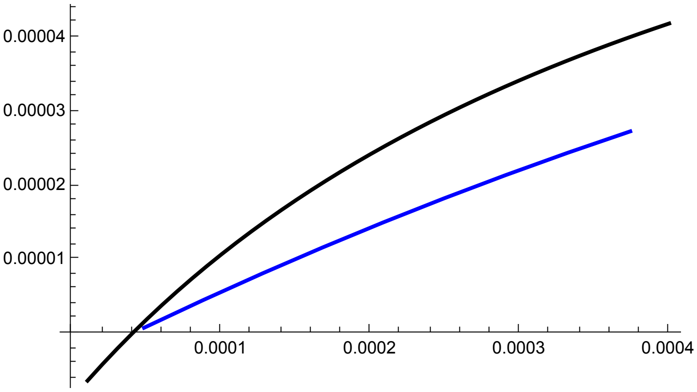


```
In[●]:= Egs = gsu;
```

```
In[●]:=
```

#### Accumulate Plots: avgciAciP and ciAciP are state 1 ref curves

*In[•]:=*

```
ToExpression["OAciuP" <> ToString[Evaluate[State]] <> " = OAciuP "];
(* Aciu curve from state of choice BLUE *)
ToExpression["fmAccP" <> ToString[Evaluate[State]] <> " = fmAccP "];
(* Aci curve Farquhar model for kth areole ci, BLACK *)
ToExpression["OcuiP" <> ToString[Evaluate[State]] <> " = OcuiP "];
(*Point data: A vs  Ohmic (gas ex) upper  ci, BLUE *)
ToExpression["McckMP" <> ToString[Evaluate[State]] <> " = McckMP "];
(*Point data: A vs true mean areole avg ci, GREEN *)
ToExpression["MccAvP" <> ToString[Evaluate[State]] <> " = MccAvP "];
(*Point data: A vs FM Av inverse ci, BLACK *)
ToExpression["p" <> ToString[Evaluate[State]] <> " = p "];
(* Upper pdf distribution gs *)
ToExpression["pd" <> ToString[Evaluate[State]] <> " = pd "];
(* Lower pdf distribution gs *)
ToExpression["pu" <> ToString[Evaluate[State]] <> " = pu "];
(* Upper areole distribution gs *)
ToExpression["pl" <> ToString[Evaluate[State]] <> " = pl "];
(* Lower areole distribution gs *)
ToExpression["pT" <> ToString[Evaluate[State]] <> " = pT "];
ToExpression["pvpd" <> ToString[Evaluate[State]] <> " = pvpd "];
ToExpression["pTk" <> ToString[Evaluate[State]] <> " = pTk "];
```

##### Accumulate Data

In[•]:=

```
ToExpression["gmd" <> ToString[Evaluate[State]] <> " = gmd "];
ToExpression["ɤtd" <> ToString[Evaluate[State]] <> " = ɤtd "];
ToExpression["AkGT" <> ToString[Evaluate[State]] <> " = AkGT "];
ToExpression["Egs" <> ToString[Evaluate[State]] <> " = Egs "];
ToExpression["gsET" <> ToString[Evaluate[State]] <> " = gsET "];
ToExpression["VPDM" <> ToString[Evaluate[State]] <> " = VPDM "];
ToExpression["LFA" <> ToString[Evaluate[State]] <> " = LFA "];
ToExpression["LFAErr" <> ToString[Evaluate[State]] <> " = LFAErr "];
ToExpression["ciUErr" <> ToString[Evaluate[State]] <> " = ciUErr "];
ToExpression["gsuErr" <> ToString[Evaluate[State]] <> " = gsuErr "];
ToExpression["NRMSEU" <> ToString[Evaluate[State]] <> " = NRMSEU "];
ToExpression["RMSEU" <> ToString[Evaluate[State]] <> " = RMSEU "];
ToExpression["OgmErr" <> ToString[Evaluate[State]] <> " = OgmErr "];
ToExpression["MgmkErr" <> ToString[Evaluate[State]] <> " = MgmkErr "];
ToExpression["MgiasckErr" <> ToString[Evaluate[State]] <> " = MgiasckErr"];
ToExpression["gsuErr" <> ToString[Evaluate[State]] <> " = gsuErr"];
ToExpression["gsErr" <> ToString[Evaluate[State]] <> " = gsErr"];
```

### 3. Create bimodal distribution of stomatal conductances as function of instances on y axis

##### Specify upper and lower gs distributions (normalized to leaf area), alignment (1,0), and # of areoles for discretization (Anum)

In[•]:=

```
State = 3;
align = alignlist〚State〛;
(* set alighment to 1 for upper low matched to lower low gs,
or 0 for upper low matched to lower high gs *)
(* number of areoles *)
```

In[•]:=

```
ToExpression["ɤu=" <> "Dsu" <> ToString[Evaluate[State]]]
```

Out[•]=

$$1.32981\, e^{-22.2222\,(-0.8+x)^2} + 1.32981\, e^{-22.2222\,(-0.4+x)^2}$$

In[•]:=

```
ToExpression["ɤl=" <> "Dsl" <> ToString[Evaluate[State]]]
```

Out[•]=

$$2.65962\, e^{-22.2222\,(-0.6+x)^2}$$

##### Find normalization condition: Laisk eq 4 such that y axis is proportion of all

#### stomata/leaf area characterized by that conductance value given by the x axis

*In[•]:=* $\textbf{norm} = \textbf{Re}\left[\int_0^{\infty} \gamma u \, dx\right]$

*Out[•]=*

0.998085

*In[•]:=* $\gamma un = \gamma u / \textbf{norm}$

*Out[•]=*

$$1.00192 \left(1.32981 \, e^{-22.2222 \, (-0.8+x)^2} + 1.32981 \, e^{-22.2222 \, (-0.4+x)^2}\right)$$

*In[•]:=* $\textbf{Re}\left[\int_0^{\infty} \gamma un \, dx\right]$

*Out[•]=*

1.

*In[•]:=*

```
p = Plot[γun, {x, 0, xrange}, PlotRange → All, PlotStyle → {clist〚State〛, Thick}]
```

*Out[•]=*

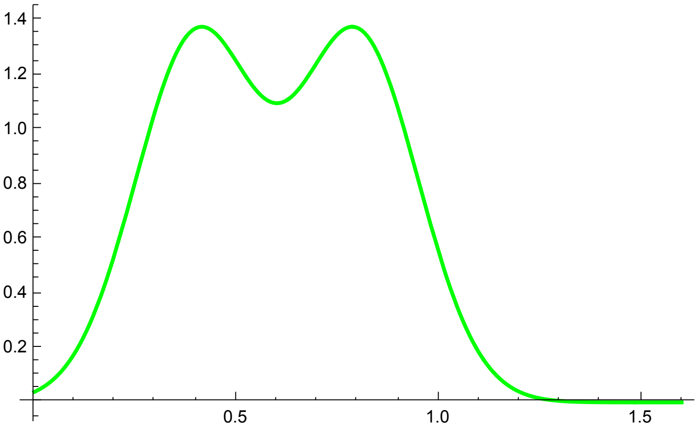


#### What is the mean values of this distribution of conductances?

*In[•]:=* $\textbf{gsu} = \textbf{Re}\left[\int_0^{\infty} \gamma un \, x \, dx\right]$

*Out[•]=*

0.60124

#### Try to discretize gs; first find the bounding gs values from low to high that describe equal fractions of leaf area

*In[•]:=*

```
Clear[y]
```

*In[•]:=*

```
gint = Table[0, Anum];
```

*In[•]:=*

```
areole = Table[0, Anum];
```

*In[•]:=*

```
Do[sol = NSolve[∫_0^y γun ⅆx == i / Anum, y, Reals];
 areole〚i〛 = i / Anum - (i - 1) / Anum;
 y = y /. sol;
 gint〚i〛 = y〚1〛;
 Clear[y], {i, 1, Anum - 1}]
```

*In[•]:=*

```
SolL = NSolve[∫_0^y γun ⅆx == .99999, y, Reals]
```

*Out[•]=*

```
{{y → 1.41619}}
```

*In[•]:=*

```
yL = y /. SolL
```

*Out[•]=*

```
{1.41619}
```

*In[•]:=*

```
gint〚Anum〛 = yL〚1〛
```

*Out[•]=*

```
1.41619
```

Find the average value of gs for each of these intervals and add cuticular conductance in parallel

*In[•]:=*

```
gdisc = Table[0, Length[gint]];
```

*In[•]:=*

```
gdisc〚1〛 = ctk + Re[∫_0^gint〚1〛 γun x ⅆx]
```

*Out[•]=*

```
0.000643379
```

*In[•]:=*

```
Do[gdisc〚i〛 = ctk + Re[∫_gint〚i-1〛^gint〚i〛 γun x ⅆx], {i, 2, Anum}]
```

gdisc are the average conductances for each equal area patch of areole (1/L): sum them up to find the global average (equal weights add to 1)

*In[•]:=*

$$\sum_{i=1}^{\text{Anum}} \text{gdisc}[\![i]\!]$$

*Out[•]=*

```
0.601226
```

---

### Lower surface

Try to discretize gs; first find the bounding gs values from low to high that describe equal fractions of leaf area

```
In[•]:= Clear[y]

In[•]:= gintl = Table[ctk, Anum];

In[•]:= areole = Table[0, Anum];
```

##### Find the average value of gs for each of these intervals

```
In[•]:= gdiscl = Table[ctk, Length[gint]];
```

##### gdisc are the average conductances for each equal area patch of areole (1/L): sum them up to find the global average (equal weights add to 1)

In[•]:= $$\text{gsu} = \sum_{i=1}^{\text{Anum}} \text{gdisc}[\![i]\!] \;;$$

In[•]:= $$\text{gsl} = \sum_{i=1}^{\text{Anum}} \text{gdiscl}[\![i]\!]$$

```
Out[•]=
        0.
```

##### Plot areole by areole conductances: upper, lower total (in parallel for CO2 uptake, not inert gas transport)

```
In[•]:= pu = ListPlot[Anum * gdisc, PlotStyle → clist〚State〛];

In[•]:= pl = ListPlot[Anum * gdiscl, PlotStyle → clist〚State〛];

In[•]:= gdiscT = Table[0, Anum];

In[•]:= Do[gdiscT〚i〛 = Anum (gdisc〚i〛 + gdiscl〚i〛), {i, 1, Anum}]

In[•]:= pT = ListPlot[gdiscT, PlotStyle → clist〚State〛];
```

##### Describe normalized dispersion of areole conductances around mean for upper surface

```
In[•]:= sqergsu = Table[0, Anum];

In[•]:= Do[sqergsu〚i〛 = (Anum gdisc〚i〛 - gsu)^2, {i, 1, Anum}]

In[•]:= RMSEU = Sqrt[Total[sqergsu] / Anum];

In[•]:= NRMSEU = RMSEU / gsu;
```

#### Calculations of areole by areole

As vcmax is scaled to whole leaf, need to solve each areole as if it were a whole leaf: gs is re-normalized to whole leaf by Anum, and when totaling Ak to find gas exchange observed value (whole leaf) divide total by Anum.

#### Declare variables

```
In[•]:= Ak = Table[Symbol["A" <> ToString[i]], {i, Anum}];

In[•]:= Avk = Table[0, Length[Anum]];

In[•]:= solk = Table[0, Anum];
        ciUk = Table[0, Anum];
        ciLk = Table[0, Anum];
        AUk = Table[0, Anum];
        ALk = Table[0, Anum];
        At = Table[Atot, Length[Ak]];
        Aktot = Table[0, Anum];
        lowA = Table[0, Anum];
        highA = Table[0, Anum];
        avgc = Table[0, Anum];
        cck = Table[0, Anum];
        fc = Table[0, Anum];
        sol = Table[0, Length[calist]]

Out[•]=
        {0, 0, 0, 0, 0, 0, 0, 0, 0}
```

Create a table of areole solutions to be solved for individual Aks and cl given stomatal distributions and cu.

```
In[•]:= Do[fc〚i〛 = c[Anum gdisc〚i〛, Anum gdiscl〚i〛, Ak〚i〛], {i, 1, Anum}]
        (* At this point Ak is a list of variables A1,A2...A100 *)

In[•]:= fc;
```

Find expressions (using true conductances) for avg ci and cc,k to feed into Farquhar model to find areole specific A (Ak)

In[•]:= $\text{avgc} = \frac{1}{L} \int_0^L \text{fc} \, dz;$

```
In[•]:= cck = avgc - Ak / gm;
```

#### Find expressions for fluxes of CO2 from each areole as functions of Ak and cl

In[•]:= $\text{lowA} = -\frac{\phi\, \text{cD}}{1.6\, \tau}\, \partial_z\, \text{fc} \;/.\; z \to L;$

In[•]:= $\text{highA} = -\frac{\phi\, \text{cD}}{1.6\, \tau}\, \partial_z\, \text{fc} \;/.\; z \to 0;$

#### Find expressions for Farquhar model A for each areole Avk from avg ci expressions as functions of Ak and cl and start equation list with constraint all lower fluxes sum to zero

```
In[•]:= Avk = Av /. cc → cck;

In[•]:= EQlist = Table[0, Anum + 1];

In[•]:= EQlist〚1〛 = cl == cu;

In[•]:= EQlist;
```

#### Add equalities between Farquhar model total assimilation per areole ‘Avk’ and total flux across upper and lower surfaces ‘highA-lowA’ (note sign convention: lower out is positive)

```
In[•]:= Do[ EQlist〚i + 1〛 = Avk〚i〛 == highA〚i〛 - lowA〚i〛, {i, 1, Anum}]
        seeds = Table[0, Anum + 1];

In[•]:= seeds〚1〛 = Transpose[{cl, cu}];

In[•]:= Aseed = Transpose[{Ak, At}];

In[•]:= Do[seeds〚i + 1〛 = Aseed〚i〛, {i, 1, Anum}];
```

#### Find solution to system for areole specific Ak and cu.<br>Loop through all ca values for A/ci curve, setting cu to ca and then solving system and building table of solutions for each ca.

```
In[•]:= seeds;

In[•]:= Do[ca = calist〚j〛;
         EQlistcu = EQlist /. cu → calist〚j〛;
         seedscu = seeds /. cu → calist〚j〛;
         sol〚j〛 = FindRoot[EQlistcu, seedscu, MaxIterations → 200], {j, 1, Length[calist]}]
```

##### Pull out particular solutions at ca=400 ‘calist[[8]]’ for all areole assimilation rates ‘Ak’ and and all areole ci gradients ‘fc.’

```
In[•]:= Aksol = Ak /. sol〚8〛 /. cu → calist〚8〛;

In[•]:= fcsol = fc /. sol〚8〛 /. cu → calist〚8〛;
```

##### Find upper and lower ci cl

```
In[•]:= ciUk = fcsol /. z → 0 /. cu → calist〚8〛;

In[•]:= ciLk = fcsol /. z → L /. cu → calist〚8〛;

In[•]:= clow = cl /. sol〚8〛 /. cu → calist〚8〛;

In[•]:= dcik = (ciUk - ciLk); (* dci for each areole *)
```

##### Find areole scale fluxes (pos is inward: sum for each leaf surface and add for total A) from cu=400 sol

```
In[•]:= Do[AUk〚i〛 = gdisc〚i〛/1.6 (cu - ciUk〚i〛), {i, 1, Anum}]

In[•]:= Do[ALk〚i〛 = gdiscl〚i〛/1.6 (clow - ciLk〚i〛), {i, 1, Anum}]

In[•]:= Do[Aktot〚i〛 = AUk〚i〛 + ALk〚i〛 /. cu → calist〚8〛, {i, 1, Anum}]
```

#### Check solution conserves CO2

##### Find average ci and cc in each individual areole

```
In[•]:= cikM = avgc /. sol〚8〛 /. cu → calist〚8〛;
        cckM = cikM - Aksol / gm;
```

##### Find A for each areole based on avg cc and Av Farquhar model (should match Ak as used avg cc to drive areole model)

```
In[•]:= AvkMcc = 10^6 Av /. cc → cckM /. cu → calist〚8〛; (* areole scale Farquhar model *)
```

##### Find totals at leaf level for different representations of total A

```
In[•]:= 10^6 Total[Aksol] / Anum (* Areole  solutions for Ak *)

Out[•]=
        23.9645
```

```
In[●]:= 10^6 Total[Aktot] (* Sum upper and lower CO2 fluxes for each areole *)

Out[●]=
        23.9645

In[●]:= Total[AvkMcc] / Anum
         (* Areole scale Farquahr model mean, should be exactly Aktot *)

Out[●]=
        23.9645

In[●]:= 10^6 Av /. cc → Total[cckM] / Anum
           (* Farquhar model inverted at leaf scale based on average areole mean ci *)

Out[●]=
        24.052
```

#### Check upper and lower individual areole fluxes of CO2:

```
In[●]:= AUksol = Table[0, Anum];
        ALksol = Table[0, Anum];
        Do[AUksol〚i〛 = gdisc〚i〛/1.6 (cu - ciUk〚i〛) /. cu → calist〚8〛, {i, 1, Anum}];
        Do[ALksol〚i〛 = gdiscl〚i〛/1.6 (clow - ciLk〚i〛), {i, 1, Anum}];
        AUksol 10^6 Anum;
        ALksol 10^6 Anum;
        (AUksol + ALksol) 10^6 Anum;
        Total[ALksol] (* Expected value zero *)

Out[●]=
        0.
```

#### Energy balance at areole scale: simple balance of dominant terms: absorbed radiation, sensible and latent heat: RN=H+$\lambda$E. As the areole heats up, driving force increases but so does H, leading to inhomogenous Ek.

```
In[●]:= ETk = Table[0, Anum];

In[●]:= dXk = Table[0, Anum];
        VPDk = Table[0, Anum];
        Tk = Table[0, Anum];
        RNk = Table[RN, Anum]; (* solving energy balance on leaf area basis *)

In[●]:= H = Table[0, Anum];
```

```
In[•]:= Do[Tk〚i〛 = Tl /. FindRoot[
    RNk〚i〛 == (λ (1 / (Anum gdisc〚i〛) + δ / cD) ^ -1) (χ[1, Tl] - χa) + 2 kvh / δ (Tl - Ta),
    {Tl, Ta}, MaxIterations → 200], {i, 1, Anum}]
```

```
In[•]:= Tk - 273.15
Out[•]=
{30.4745, 30.1691, 30.0209, 29.9201, 29.8428, 29.7796, 29.726, 29.6791, 29.6373,
 29.5994, 29.5647, 29.5326, 29.5026, 29.4743, 29.4476, 29.4222, 29.3979,
 29.3746, 29.3521, 29.3304, 29.3093, 29.2888, 29.2688, 29.2493, 29.2302,
 29.2114, 29.1929, 29.1747, 29.1567, 29.1388, 29.1212, 29.1036, 29.0862,
 29.0688, 29.0515, 29.0342, 29.0169, 28.9996, 28.9823, 28.965, 28.9476, 28.9302,
 28.9127, 28.8953, 28.8778, 28.8604, 28.843, 28.8257, 28.8085, 28.7915,
 28.7747, 28.7582, 28.742, 28.7261, 28.7106, 28.6954, 28.6806, 28.6663,
 28.6523, 28.6387, 28.6254, 28.6125, 28.6, 28.5878, 28.5758, 28.5641, 28.5527,
 28.5415, 28.5305, 28.5197, 28.5091, 28.4986, 28.4883, 28.478, 28.4678,
 28.4577, 28.4477, 28.4376, 28.4276, 28.4175, 28.4075, 28.3973, 28.387,
 28.3767, 28.3661, 28.3554, 28.3444, 28.3331, 28.3215, 28.3094, 28.2968,
 28.2835, 28.2693, 28.254, 28.2373, 28.2186, 28.1969, 28.1703, 28.134, 28.0598}
```

```
In[•]:= Ta - 273.15
Out[•]=
28.31
```

```
In[•]:= Do[dXk〚i〛 = (χ[1, Tk〚i〛] - χa), {i, 1, Anum}];
```

```
In[•]:= dXk
Out[•]=
{0.0145901, 0.0138397, 0.0134798, 0.0132364, 0.0130507, 0.0128996, 0.0127715,
 0.0126599, 0.0125606, 0.0124708, 0.0123887, 0.0123128, 0.012242, 0.0121755,
 0.0121126, 0.0120529, 0.0119959, 0.0119413, 0.0118887, 0.011838, 0.0117888,
 0.011741, 0.0116945, 0.011649, 0.0116045, 0.0115609, 0.011518, 0.0114757,
 0.011434, 0.0113927, 0.0113519, 0.0113114, 0.0112711, 0.0112311, 0.0111912,
 0.0111513, 0.0111116, 0.0110719, 0.0110321, 0.0109924, 0.0109526, 0.0109127,
 0.0108728, 0.0108329, 0.010793, 0.0107532, 0.0107136, 0.0106742, 0.0106352,
 0.0105965, 0.0105584, 0.0105209, 0.0104841, 0.0104481, 0.010413, 0.0103787,
 0.0103453, 0.0103128, 0.0102813, 0.0102506, 0.0102207, 0.0101917, 0.0101635,
 0.010136, 0.0101091, 0.0100829, 0.0100572, 0.0100321, 0.0100075, 0.0099833,
 0.00995948, 0.009936, 0.00991281, 0.00988987, 0.00986714, 0.00984456,
 0.0098221, 0.00979971, 0.00977733, 0.00975493, 0.00973245, 0.00970983,
 0.00968701, 0.00966392, 0.00964049, 0.00961663, 0.00959224, 0.0095672,
 0.00954136, 0.00951456, 0.00948656, 0.00945709, 0.00942574, 0.009392,
 0.00935506, 0.0093137, 0.00926582, 0.00920729, 0.00912761, 0.00896499}
```

```
In[•]:= Do[ETk〚i〛 = dXk〚i〛 ((1 / (Anum gdisc〚i〛) + δ / cD) ^ -1), {i, 1, Anum}]
```

*In[•]:=* **ETk;**

*In[•]:=* **λE = λ ETk;**

*In[•]:=* **Do[H〚i〛 = 2 kvh / δ (Tk〚i〛 – Ta), {i, 1, Anum}]**

*In[•]:=* **H;**

*In[•]:=* **Do[VPDk〚i〛 = dXk〚i〛 Patm 10^–3, {i, 1, Anum}]**

*In[•]:=* $\text{dXM} = (1 / \text{Anum}) \sum_{i=1}^{\text{Anum}} \text{dXk}[\![i]\!]$

*Out[•]=*

0.0108062

*In[•]:=* $\text{VPDM} = (1 / \text{Anum}) \sum_{i=1}^{\text{Anum}} \text{VPDk}[\![i]\!]$

*Out[•]=*

1.09467

*In[•]:=* $\text{ETM} = (1 / \text{Anum}) \sum_{i=1}^{\text{Anum}} \text{ETk}[\![i]\!]$

*Out[•]=*

0.00466663

*In[•]:=* $\text{gsET} = \left( \frac{\text{dXM}}{\text{ETM}} - \frac{\delta}{\text{cD}} \right) \wedge -1$

*Out[•]=*

0.550771

*In[•]:=* **gsu – gsET**

*Out[•]=*

0.0504551

#### Check that calculation of gs from E and dX at areole level unbiased

*In[•]:=* **gsETk = Table[0, Anum];**

*In[•]:=* $\text{Do}\left[\text{gsETk}[\![i]\!] = \left( \frac{\text{dXk}[\![i]\!]}{\text{ETk}[\![i]\!]} - \frac{\delta}{\text{cD}} \right) \wedge -1, \{i, 1, \text{Anum}\}\right]$

*In[•]:=* **gsETk;**

*In[•]:=* $\text{gsETkM} = (1 / \text{Anum}) \sum_{i=1}^{\text{Anum}} \text{gsETk}[\![i]\!]$

*Out[•]=*

0.601226

*In[•]:=*

```
gsETkMErr = (gsETkM - gsu) / gsu
```

*Out[•]=*

$1.8466 \times 10^{-16}$

##### EB plots of VPD and Temperature across areoles

*In[•]:=*

```
pvpd = ListPlot[VPDk, PlotStyle → clist〚State〛]
```

*Out[•]=*

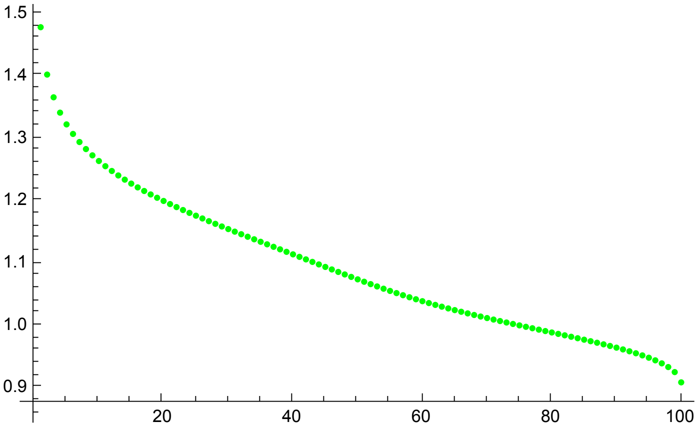


*In[•]:=*

```
pTk = ListPlot[Tk - 273.15, PlotStyle → clist〚State〛]
```

*Out[•]=*

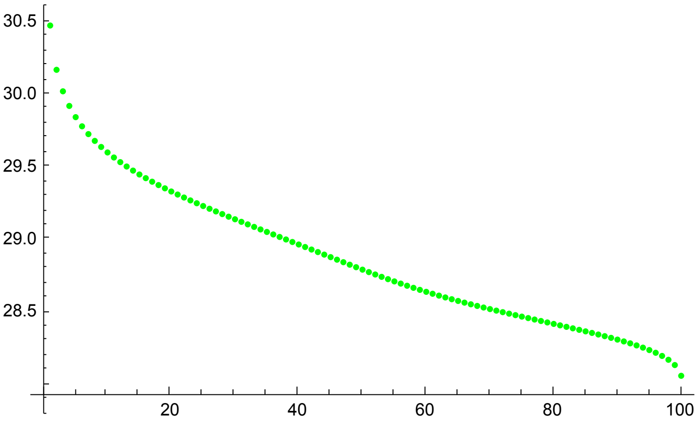


#### Find Ohmic Equivalent terms as observed by gas exchange (assuming here than ct, ctk=0 so all fluxes over upper surface only.)

*In[•]:=*

```
AkGT = Total[Aktot];
(* Gas ex measures total CO2 flux into leaf: for some experiments lower
   is net zero aso thia represents total CO2 into upper surface *)
```

##### Ohmic model ci,u based on observed upper surface gx (AkGT, gsET)

```
In[•]:= Ocui = cu - 1.6 AkGT / gsET /. cu → calist〚8〛
Out[•]=
        0.000330383
```

#### Areole (true) ci measures and aggregates (mean across areoles ))

```
In[•]:= ciukM = Total[ciUk] / Anum;

In[•]:= cilkM = Total[ciLk] / Anum;

In[•]:= McckM = Total[cckM] / Anum ;(* mean of cc's across areoles *)

In[•]:= McikM = Total[cikM] / Anum; (* mean of average ci's across areoles *)

In[•]:= dcikM = Total[dcik] / Anum; (* average dci across all areoles *)

In[•]:= Mgmk = AkGT / (McikM - McckM)
Out[•]=
        0.2

In[•]:= Mgiasck = AkGT / (3 (ciukM - McikM))
Out[•]=
        1.57031

In[•]:= MgmkErr = (gm - Mgmk) / gm;
        MgiasckErr = (giasc - Mgiasck) / giasc;
```

##### Inverse modeling of Ohmic avg ci, ciu, cc from true FM fed A averaged across leaf surface and true gm, giasc compared to areole mean quantities: Expected to hold for all sims (Check) as products of areole specific properties with constants (gm, giasc) should be well-behaved.

```
In[•]:= MccAv = cc /. FindRoot[AkGT == Av, {cc, McckM}]
Out[•]=
        0.000197519

In[•]:= MciAv = MccAv + AkGT / gm
Out[•]=
        0.000317341

In[•]:= MciAVErr = 100 (McikM - MciAv) / McikM
Out[•]=
        0.238219
```

```
In[•]:= MciuAv = MciAv + AkGT / (3 giasc)
Out[•]=
        0.000322428

In[•]:= MciuAvErr = 100 (ciukM - MciuAv) / ciukM
Out[•]=
        0.23447
```

##### Ohmic gm inference based on current observed gias,c AkGT and inverted FM to get Ohmic cc (MccAv)

```
In[•]:= Ogm = AkGT / (Ocui - MccAv)
Out[•]=
        0.180369
```

##### Ohmic errors relative to true areole means: This comparison is valid if areole means behave well above

```
In[•]:= ciUErr = 100 (ciukM - Ocui) / ciukM
           (* Percent error of upper ci calculated gas ex vs true areole mean value *)
Out[•]=
        -2.22683

In[•]:= gsuErr = 100 (gsu - (1.6 AkGT / (cu - MciuAv))) / gsu /.
          cu → calist〚8〛 (* Percent error in GX Ob gsET relative to corrected
            value that gives Fm expected value of ci in OHmic calculation. *)
Out[•]=
        17.7859

In[•]:= gsErr = 100 (gsET - gsu) / gsu (* Error in apparent gsET vs true gsu *)
Out[•]=
        -8.39203

In[•]:= OgmErr = 100 (gm - Ogm) / gm
Out[•]=
        9.81573
```

#### Plot A/ci results

```
In[•]:= fmcc = 10^-6 Table[10 i, {i, 1, 40}];

In[•]:= fmA = Av /. cc → fmcc;

In[•]:= fmAcc = Transpose[{fmcc, fmA}];
        fmAccP = ListPlot[fmAcc, PlotStyle → Black, Joined → True];
        (* True Farquhar model A/ci relation at areole scale *)
```

```
In[•]:= OcuiP = ListPlot[{{Ocui, AkGT}}, PlotStyle → Blue]; (* gas x cui *)

In[•]:= McckMP = ListPlot[{{McckM, AkGT}}, PlotStyle → Green];
        (* Measured A vs actual mean areole average ci*)

In[•]:= MccAvP = ListPlot[{{MccAv, AkGT}}, PlotStyle → Black];
        (* Measured A vs FM Av inverse cc*)

In[•]:= Show[McckMP, MccAvP] (*Black dot should cover green dot*)
```

*Out[•]=*

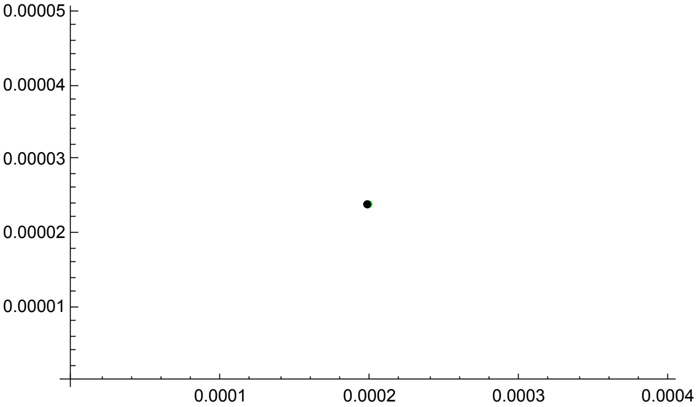


```
In[•]:= Show[fmAccP, OcuiP, MccAvP] (* Black is Fm cc, Blue dot is GX value ciu *)
```

*Out[•]=*

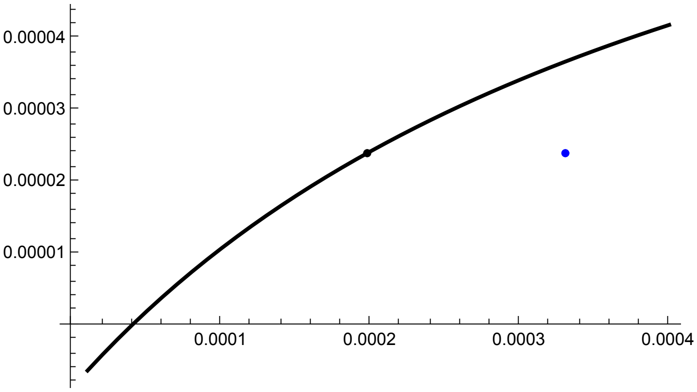


#### Scaled A/ci curves at areole scale: ‘acik’ is areole avg ci and A from solution so should follow FM; aciUk is ciU vs sum of upper and lower fluxes (should be equal to Aksol).

```
In[•]:= Acik = Transpose[{10^6 cikM, 10^6 Aksol}];
        AciUk = Transpose[{10^6 ciUk, 10^6 Anum Aktot}];
        AUciUk = Transpose[{10^6 ciUk, 10^6 Anum AUksol}];

In[•]:= AcikP = ListPlot[Acik, PlotStyle → {Red, Thick}];

In[•]:= AciUkP = ListPlot[AciUk, PlotStyle → {Blue, Thick}];
```

```
In[•]:= AUciUkP = ListPlot[AUciUk, PlotStyle → {Magenta, Thick}];

In[•]:= scfmAci = Transpose[{10^6 fmcc, 10^6 fmA}];
        scfmAciP = ListPlot[scfmAci, PlotStyle → {Black, Thick}, Joined → True];
        (* True Farquhar model A/ci relation at areole scale *)

In[•]:= scOcuiP = ListPlot[{{10^6 Ocui, 10^6 AkGT}},
           PlotStyle → Blue, PlotMarkers → "OpenMarkers"]; (* gas x cui *)

In[•]:= Show[scfmAciP, AUciUkP, AciUkP, AcikP, scOcuiP, PlotRange → All, AxesOrigin → {0, 0},
         AxesStyle → Directive[Black, 28], ImageSize → 600, AspectRatio → 1]

Out[•]=
```

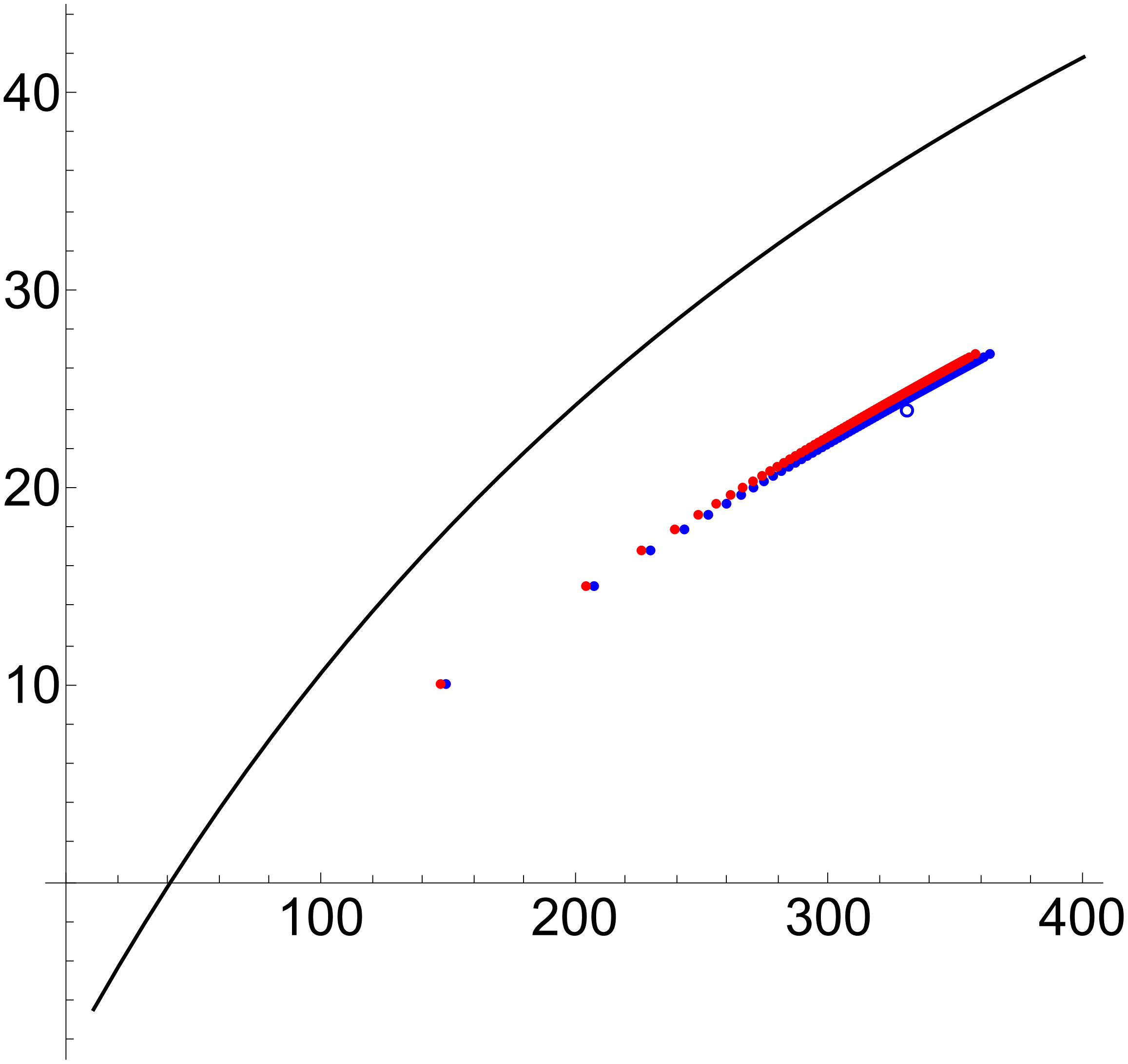


#### Build A Ociu curve from all solutions

```
In[•]:= sol〚1〛;
```

*In[•]:=*

```
AllOcui = Table[0, Length[calist]];

AllAkGT = Table[0, Length[calist]];
```

*In[•]:=*

```
Do[ca = calist〚j〛;
  Aksol = Ak /. sol〚j〛 /. cu → calist〚j〛;
  fcsol = fc /. sol〚j〛 /. cu → calist〚j〛;
  ciUk = fcsol /. z → 0 /. cu → calist〚j〛;
  ciLk = fcsol /. z → L /. cu → calist〚j〛;
  clow = cl /. sol〚j〛 /. cu → calist〚j〛;
  AkGT = Total[Aksol] / Anum;
  Ocui = cu - 1.6 AkGT / (gsET) (* Ohmic upper ci*) /. cu → calist〚j〛;
  AllOcui〚j〛 = Ocui;
  AllAkGT〚j〛 = AkGT;
  OAciu = Transpose[{AllOcui, AllAkGT}], {j, 1, Length[calist]}];
```

*In[•]:=*

```
OAciuP = ListPlot[OAciu, PlotStyle → Blue, Joined → True];
(* State 1 ref curve gasx cui *)
```

Black line is Farquhar model and areole scale true relation, Red is gas ex A/ci based on Ohmic ci_avg using Ogiasc, Blue is Ohmic A/ciu.

*In[•]:=*

```
Show[OAciuP, fmAccP, PlotRange → All]
```

*Out[•]=*

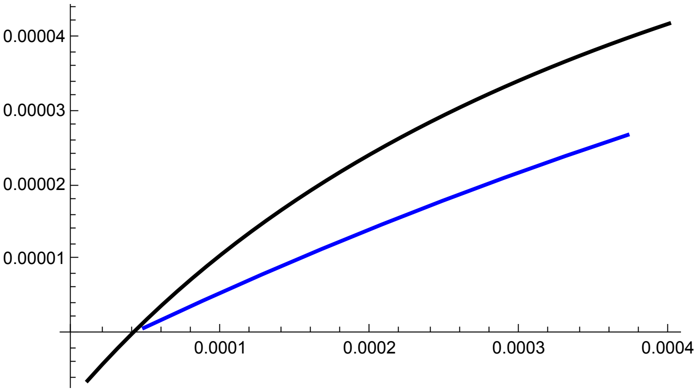


*In[•]:=*

```
Egs = gsu;
```

*In[•]:=*

#### Accumulate Plots: avgciAciP and ciAciP are state 1 ref curves

*In[•]:=*

```
ToExpression["OAciuP" <> ToString[Evaluate[State]] <> " = OAciuP "];
(* Aciu curve from state of choice BLUE *)
ToExpression["fmAccP" <> ToString[Evaluate[State]] <> " = fmAccP "];
(* Aci curve Farquhar model for kth areole ci, BLACK *)
ToExpression["OcuiP" <> ToString[Evaluate[State]] <> " = OcuiP "];
(*Point data: A vs  Ohmic (gas ex) upper  ci, BLUE *)
ToExpression["McckMP" <> ToString[Evaluate[State]] <> " = McckMP "];
(*Point data: A vs true mean areole avg ci, GREEN *)
ToExpression["MccAvP" <> ToString[Evaluate[State]] <> " = MccAvP "];
(*Point data: A vs FM Av inverse ci, BLACK *)
ToExpression["p" <> ToString[Evaluate[State]] <> " = p "];
(* Upper pdf distribution gs *)
ToExpression["pd" <> ToString[Evaluate[State]] <> " = pd "];
(* Lower pdf distribution gs *)
ToExpression["pu" <> ToString[Evaluate[State]] <> " = pu "];
(* Upper areole distribution gs *)
ToExpression["pl" <> ToString[Evaluate[State]] <> " = pl "];
(* Lower areole distribution gs *)
ToExpression["pT" <> ToString[Evaluate[State]] <> " = pT "];
ToExpression["pvpd" <> ToString[Evaluate[State]] <> " = pvpd "];
ToExpression["pTk" <> ToString[Evaluate[State]] <> " = pTk "];
```

##### Accumulate Data

*In[•]:=*

```
ToExpression["gmd" <> ToString[Evaluate[State]] <> " = gmd "];
ToExpression["γtd" <> ToString[Evaluate[State]] <> " = γtd "];
ToExpression["AkGT" <> ToString[Evaluate[State]] <> " = AkGT "];
ToExpression["Egs" <> ToString[Evaluate[State]] <> " = Egs "];
ToExpression["gsET" <> ToString[Evaluate[State]] <> " = gsET "];
ToExpression["VPDM" <> ToString[Evaluate[State]] <> " = VPDM "];
ToExpression["LFA" <> ToString[Evaluate[State]] <> " = LFA "];
ToExpression["LFAErr" <> ToString[Evaluate[State]] <> " = LFAErr "];
ToExpression["ciUErr" <> ToString[Evaluate[State]] <> " = ciUErr "];
ToExpression["gsuErr" <> ToString[Evaluate[State]] <> " = gsuErr "];
ToExpression["NRMSEU" <> ToString[Evaluate[State]] <> " = NRMSEU "];
ToExpression["RMSEU" <> ToString[Evaluate[State]] <> " = RMSEU "];
ToExpression["OgmErr" <> ToString[Evaluate[State]] <> " = OgmErr "];
ToExpression["MgmkErr" <> ToString[Evaluate[State]] <> " = MgmkErr "];
ToExpression["MgiasckErr" <> ToString[Evaluate[State]] <> " = MgiasckErr"];
ToExpression["gsuErr" <> ToString[Evaluate[State]] <> " = gsuErr"];
ToExpression["gsErr" <> ToString[Evaluate[State]] <> " = gsErr"];
```

### 4. Create bimodal distribution of stomatal conductances as function of instances on y axis

##### Specify upper and lower gs distributions (normalized to leaf area), alignment (1,0), and # of areoles for discretization (Anum)

*In[•]:=*

```
State = 4;
align = alignlist〚State〛;
(* set alighment to 1 for upper low matched to lower low gs,
or 0 for upper low matched to lower high gs *)
(* number of areoles *)
```

*In[•]:=*

```
ToExpression["γu=" <> "Dsu" <> ToString[Evaluate[State]]]
```

*Out[•]=*

$$1.32981 \, e^{-22.2222 \, (-0.9+x)^2} + 1.99471 \, e^{-50. \, (-0.3+x)^2}$$

*In[•]:=*

```
ToExpression["γl=" <> "Dsl" <> ToString[Evaluate[State]]]
```

*Out[•]=*

$$2.65962 \, e^{-22.2222 \, (-0.6+x)^2}$$

##### Find normalization condition: Laisk eq 4 such that y axis is proportion of all

#### stomata/leaf area characterized by that conductance value given by the x axis

*In[●]:=* $\mathbf{norm = Re\left[\int_0^{\infty} \gamma u \, dx\right]}$

*Out[●]=*

0.999325

*In[●]:=* $\mathbf{\gamma un = \gamma u / norm}$

*Out[●]=*

$$1.00068 \left(1.32981 \, e^{-22.2222 \, (-0.9+x)^2} + 1.99471 \, e^{-50. \, (-0.3+x)^2}\right)$$

*In[●]:=* $\mathbf{Re\left[\int_0^{\infty} \gamma un \, dx\right]}$

*Out[●]=*

1.

*In[●]:=*

```
p = Plot[γun, {x, 0, xrange}, PlotRange → All, PlotStyle → {clist〚State〛, Thick}]
```

*Out[●]=*

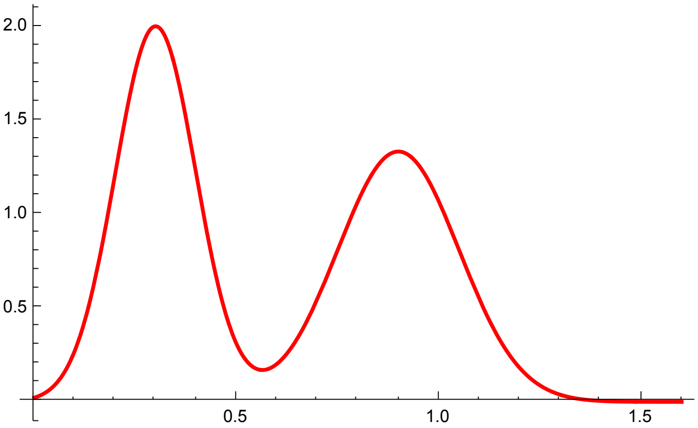



#### What is the mean values of this distribution of conductances?

*In[●]:=* $\mathbf{gsu = Re\left[\int_0^{\infty} \gamma un \; x \, dx\right]}$

*Out[●]=*

0.600424

#### Try to discretize gs; first find the bounding gs values from low to high that describe equal fractions of leaf area

*In[●]:=*

```
Clear[y]
```

*In[●]:=*

```
gint = Table[0, Anum];
```

*In[●]:=*

```
areole = Table[0, Anum];
```

*In[•]:=*

```
Do[sol = NSolve[∫_0^y γun ⅆx == i / Anum, y, Reals];
 areole〚i〛 = i / Anum - (i - 1) / Anum;
 y = y /. sol;
 gint〚i〛 = y〚1〛;
 Clear[y], {i, 1, Anum - 1}]
```

*In[•]:=*

```
SolL = NSolve[∫_0^y γun ⅆx == .99999, y, Reals]
```

*Out[•]=*

```
{{y → 1.51615}}
```

*In[•]:=*

```
yL = y /. SolL
```

*Out[•]=*

```
{1.51615}
```

*In[•]:=*

```
gint〚Anum〛 = yL〚1〛
```

*Out[•]=*

```
1.51615
```

##### Find the average value of gs for each of these intervals and add cuticular conductance in parallel

*In[•]:=*

```
gdisc = Table[0, Length[gint]];
```

*In[•]:=*

```
gdisc〚1〛 = ctk + Re[∫_0^gint〚1〛 γun x ⅆx]
```

*Out[•]=*

```
0.000662781
```

*In[•]:=*

```
Do[gdisc〚i〛 = ctk + Re[∫_gint〚i-1〛^gint〚i〛 γun x ⅆx], {i, 2, Anum}]
```

##### gdisc are the average conductances for each equal area patch of areole (1/L): sum them up to find the global average (equal weights add to 1)

*In[•]:=*

$$\sum_{i=1}^{Anum} gdisc[\![i]\!]$$

*Out[•]=*

```
0.600409
```

---

#### Lower surface

##### Try to discretize gs; first find the bounding gs values from low to high that describe equal fractions of leaf area

```
In[•]:= Clear[y]

In[•]:= gintl = Table[ctk, Anum];

In[•]:= areole = Table[0, Anum];
```

##### Find the average value of gs for each of these intervals

```
In[•]:= gdiscl = Table[ctk, Length[gint]];
```

##### gdisc are the average conductances for each equal area patch of areole (1/L): sum them up to find the global average (equal weights add to 1)

In[•]:= $$gsu = \sum_{i=1}^{Anum} gdisc[\![i]\!] \, ;$$

In[•]:= $$gsl = \sum_{i=1}^{Anum} gdiscl[\![i]\!]$$

```
Out[•]=
        0.
```

##### Plot areole by areole conductances: upper, lower total (in parallel for CO2 uptake, not inert gas transport)

```
In[•]:= pu = ListPlot[Anum * gdisc, PlotStyle → clist〚State〛];

In[•]:= pl = ListPlot[Anum * gdiscl, PlotStyle → clist〚State〛];

In[•]:= gdiscT = Table[0, Anum];

In[•]:= Do[gdiscT〚i〛 = Anum (gdisc〚i〛 + gdiscl〚i〛), {i, 1, Anum}]

In[•]:= pT = ListPlot[gdiscT, PlotStyle → clist〚State〛];
```

##### Describe normalized dispersion of areole conductances around mean for upper surface

```
In[•]:= sqergsu = Table[0, Anum];

In[•]:= Do[sqergsu〚i〛 = (Anum gdisc〚i〛 - gsu)^2, {i, 1, Anum}]

In[•]:= RMSEU = Sqrt[Total[sqergsu] / Anum];

In[•]:= NRMSEU = RMSEU / gsu;
```

---

#### Calculations of areole by areole

As vcmax is scaled to whole leaf, need to solve each areole as if it were a whole leaf: gs is re-normalized to whole leaf by Anum, and when totaling Ak to find gas exchange observed value (whole leaf) divide total by Anum.

Declare variables

```
In[•]:= Ak = Table[Symbol["A" <> ToString[i]], {i, Anum}];

In[•]:= Avk = Table[0, Length[Anum]];

In[•]:= solk = Table[0, Anum];
        ciUk = Table[0, Anum];
        ciLk = Table[0, Anum];
        AUk = Table[0, Anum];
        ALk = Table[0, Anum];
        At = Table[Atot, Length[Ak]];
        Aktot = Table[0, Anum];
        lowA = Table[0, Anum];
        highA = Table[0, Anum];
        avgc = Table[0, Anum];
        cck = Table[0, Anum];
        fc = Table[0, Anum];
        sol = Table[0, Length[calist]]

Out[•]=
        {0, 0, 0, 0, 0, 0, 0, 0, 0}
```

Create a table of areole solutions to be solved for individual Aks and cl given stomatal distributions and cu.

```
In[•]:= Do[fc⟦i⟧ = c[Anum gdisc⟦i⟧, Anum gdiscl⟦i⟧, Ak⟦i⟧], {i, 1, Anum}]
        (* At this point Ak is a list of variables A1,A2...A100 *)

In[•]:= fc;
```

Find expressions (using true conductances) for avg ci and cc,k to feed into Farquhar model to find areole specific A (Ak)

In[•]:= $\text{avgc} = \frac{1}{L} \int_0^L \text{fc} \, dz;$

```
In[•]:= cck = avgc - Ak / gm;
```

#### Find expressions for fluxes of CO2 from each areole as functions of Ak and cl

In[•]:= $\text{lowA} = -\frac{\phi\, \text{cD}}{1.6\, \tau}\, \partial_z\, \text{fc} \;/.\; z \to L;$

In[•]:= $\text{highA} = -\frac{\phi\, \text{cD}}{1.6\, \tau}\, \partial_z\, \text{fc} \;/.\; z \to 0;$

#### Find expressions for Farquhar model A for each areole Avk from avg ci expressions as functions of Ak and cl and start equation list with constraint all lower fluxes sum to zero

```
In[•]:= Avk = Av /. cc → cck;

In[•]:= EQlist = Table[0, Anum + 1];

In[•]:= EQlist〚1〛 = cl == cu;

In[•]:= EQlist;
```

#### Add equalities between Farquhar model total assimilation per areole ‘Avk’ and total flux across upper and lower surfaces ‘highA-lowA’ (note sign convention: lower out is positive)

```
In[•]:= Do[ EQlist〚i + 1〛 = Avk〚i〛 == highA〚i〛 - lowA〚i〛, {i, 1, Anum}]
        seeds = Table[0, Anum + 1];

In[•]:= seeds〚1〛 = Transpose[{cl, cu}];

In[•]:= Aseed = Transpose[{Ak, At}];

In[•]:= Do[seeds〚i + 1〛 = Aseed〚i〛, {i, 1, Anum}];
```

#### Find solution to system for areole specific Ak and cu.<br>Loop through all ca values for A/ci curve, setting cu to ca and then solving system and building table of solutions for each ca.

```
In[•]:= seeds;

In[•]:= Do[ca = calist〚j〛;
         EQlistcu = EQlist /. cu → calist〚j〛;
         seedscu = seeds /. cu → calist〚j〛;
         sol〚j〛 = FindRoot[EQlistcu, seedscu,  MaxIterations → 200], {j, 1, Length[calist]}]
```

##### Pull out particular solutions at ca=400 ‘calist[[8]]’ for all areole assimilation rates ‘Ak’ and and all areole ci gradients ‘fc.’

```
In[•]:= Aksol = Ak /. sol〚8〛 /. cu → calist〚8〛;

In[•]:= fcsol = fc /. sol〚8〛 /. cu → calist〚8〛;
```

##### Find upper and lower ci cl

```
In[•]:= ciUk = fcsol /. z → 0 /. cu → calist〚8〛;

In[•]:= ciLk = fcsol /. z → L /. cu → calist〚8〛;

In[•]:= clow = cl /. sol〚8〛 /. cu → calist〚8〛;

In[•]:= dcik = (ciUk - ciLk); (* dci for each areole *)
```

##### Find areole scale fluxes (pos is inward: sum for each leaf surface and add for total A) from cu=400 sol

```
In[•]:= Do[AUk〚i〛 = gdisc〚i〛/1.6 (cu - ciUk〚i〛), {i, 1, Anum}]

In[•]:= Do[ALk〚i〛 = gdiscl〚i〛/1.6 (clow - ciLk〚i〛), {i, 1, Anum}]

In[•]:= Do[Aktot〚i〛 = AUk〚i〛 + ALk〚i〛 /. cu → calist〚8〛, {i, 1, Anum}]
```

#### Check solution conserves CO2

##### Find average ci and cc in each individual areole

```
In[•]:= cikM = avgc /. sol〚8〛 /. cu → calist〚8〛;
        cckM = cikM - Aksol / gm;
```

##### Find A for each areole based on avg cc and Av Farquhar model (should match Ak as used avg cc to drive areole model)

```
In[•]:= AvkMcc = 10^6 Av /. cc → cckM /. cu → calist〚8〛; (* areole scale Farquhar model *)
```

##### Find totals at leaf level for different representations of total A

```
In[•]:= 10^6 Total[Aksol] / Anum (* Areole  solutions for Ak *)
Out[•]=
        23.4066
```

*In[•]:=*

```
10^6 Total[Aktot] (* Sum upper and lower CO2 fluxes for each areole *)
```

*Out[•]=*

```
23.4066
```

*In[•]:=*

```
Total[AvkMcc] / Anum
 (* Areole scale Farquahr model mean, should be exactly Aktot *)
```

*Out[•]=*

```
23.4066
```

*In[•]:=*

```
10^6 Av /. cc → Total[cckM] / Anum
   (* Farquhar model inverted at leaf scale based on average areole mean ci *)
```

*Out[•]=*

```
23.5402
```

#### Check upper and lower individual areole fluxes of CO2:

*In[•]:=*

```
AUksol = Table[0, Anum];
ALksol = Table[0, Anum];
Do[AUksol〚i〛 = gdisc〚i〛/1.6 (cu - ciUk〚i〛) /. cu → calist〚8〛, {i, 1, Anum}];
Do[ALksol〚i〛 = gdiscl〚i〛/1.6 (clow - ciLk〚i〛), {i, 1, Anum}];
AUksol 10^6 Anum;
ALksol 10^6 Anum;
(AUksol + ALksol) 10^6 Anum;
Total[ALksol] (* Expected value zero *)
```

*Out[•]=*

```
0.
```

#### Energy balance at areole scale: simple balance of dominant terms: absorbed radiation, sensible and latent heat: $RN=H+\lambda E$. As the areole heats up, driving force increases but so does H, leading to inhomogenous Ek.

*In[•]:=*

```
ETk = Table[0, Anum];
```

*In[•]:=*

```
dXk = Table[0, Anum];
VPDk = Table[0, Anum];
Tk = Table[0, Anum];
RNk = Table[RN, Anum]; (* solving energy balance on leaf area basis *)
```

*In[•]:=*

```
H = Table[0, Anum];
```

```
In[•]:= Do[Tk〚i〛 = Tl /. FindRoot[
    RNk〚i〛 == (λ (1 / (Anum gdisc〚i〛) + δ / cD) ^ -1) (χ[1, Tl] - χa) + 2 kvh / δ (Tl - Ta),
    {Tl, Ta}, MaxIterations → 200], {i, 1, Anum}]
```

```
In[•]:= Tk - 273.15
Out[•]=
{30.4639, 30.2245, 30.1161, 30.0422, 29.9852, 29.9383, 29.8982, 29.863, 29.8313,
 29.8025, 29.7759, 29.7511, 29.7279, 29.7059, 29.685, 29.665, 29.6458, 29.6273,
 29.6094, 29.5919, 29.5749, 29.5583, 29.542, 29.526, 29.5102, 29.4946,
 29.4791, 29.4637, 29.4484, 29.433, 29.4177, 29.4023, 29.3868, 29.3711,
 29.3552, 29.339, 29.3225, 29.3056, 29.2881, 29.27, 29.2511, 29.2312, 29.2101,
 29.1874, 29.1626, 29.1349, 29.1032, 29.0651, 29.0159, 28.9444, 28.8404,
 28.7484, 28.689, 28.6472, 28.6147, 28.5878, 28.5648, 28.5445, 28.5263,
 28.5097, 28.4943, 28.48, 28.4665, 28.4538, 28.4416, 28.43, 28.4188, 28.408,
 28.3976, 28.3874, 28.3775, 28.3677, 28.3582, 28.3488, 28.3395, 28.3304,
 28.3213, 28.3122, 28.3032, 28.2942, 28.2851, 28.276, 28.2669, 28.2576,
 28.2482, 28.2386, 28.2288, 28.2187, 28.2084, 28.1976, 28.1863, 28.1744,
 28.1618, 28.1482, 28.1332, 28.1165, 28.097, 28.0732, 28.0407, 27.9739}
```

```
In[•]:= Ta - 273.15
Out[•]=
28.31
```

```
In[•]:= Do[dXk〚i〛 = (χ[1, Tk〚i〛] - χa), {i, 1, Anum}];
```

```
In[•]:= dXk
Out[•]=
{0.0145639, 0.0139751, 0.0137107, 0.0135313, 0.0133935, 0.0132804, 0.0131839,
 0.0130992, 0.0130233, 0.0129542, 0.0128906, 0.0128315, 0.0127761, 0.0127237,
 0.0126739, 0.0126264, 0.0125808, 0.0125369, 0.0124944, 0.0124531, 0.0124129,
 0.0123736, 0.0123351, 0.0122972, 0.01226, 0.0122231, 0.0121867, 0.0121505,
 0.0121144, 0.0120784, 0.0120424, 0.0120063, 0.0119699, 0.0119332, 0.011896,
 0.0118582, 0.0118196, 0.0117801, 0.0117393, 0.0116971, 0.0116532, 0.0116069,
 0.0115579, 0.0115052, 0.0114477, 0.0113838, 0.0113104, 0.0112226, 0.0111093,
 0.0109452, 0.0107078, 0.0104986, 0.0103642, 0.0102697, 0.0101965, 0.0101361,
 0.0100844, 0.0100389, 0.009998, 0.00996074, 0.00992635, 0.00989431, 0.0098642,
 0.00983573, 0.00980863, 0.0097827, 0.00975778, 0.00973374, 0.00971044,
 0.00968779, 0.00966569, 0.00964408, 0.00962287, 0.009602, 0.00958142, 0.00956106,
 0.00954087, 0.0095208, 0.00950079, 0.0094808, 0.00946077, 0.00944064,
 0.00942036, 0.00939986, 0.00937907, 0.00935791, 0.00933628, 0.00931408,
 0.00929118, 0.00926741, 0.00924258, 0.00921644, 0.00918862, 0.00915865,
 0.00912582, 0.00908904, 0.00904641, 0.00899421, 0.00892303, 0.00877744}
```

```
In[•]:= Do[ETk〚i〛 = dXk〚i〛 ((1 / (Anum gdisc〚i〛) + δ / cD) ^ -1), {i, 1, Anum}]
```

```
In[•]:= ETk;

In[•]:= λE = λ ETk;

In[•]:= Do[H〚i〛 = 2 kvh / δ (Tk〚i〛 - Ta), {i, 1, Anum}]

In[•]:= H;

In[•]:= Do[VPDk〚i〛 = dXk〚i〛 Patm 10^-3, {i, 1, Anum}]
```

In[•]:= $$dXM = (1 / Anum) \sum_{i=1}^{Anum} dXk[\![i]\!]$$

Out[•]=

0.0109663

In[•]:= $$VPDM = (1 / Anum) \sum_{i=1}^{Anum} VPDk[\![i]\!]$$

Out[•]=

1.11088

In[•]:= $$ETM = (1 / Anum) \sum_{i=1}^{Anum} ETk[\![i]\!]$$

Out[•]=

0.00451174

In[•]:= $$gsET = \left(\frac{dXM}{ETM} - \frac{\delta}{cD}\right)\wedge -1$$

Out[•]=

0.517972

```
In[•]:= gsu - gsET
```

Out[•]=

0.0824365

#### Check that calculation of gs from E and dX at areole level unbiased

```
In[•]:= gsETk = Table[0, Anum];
```

In[•]:= $$Do\left[gsETk[\![i]\!] = \left(\frac{dXk[\![i]\!]}{ETk[\![i]\!]} - \frac{\delta}{cD}\right)\wedge -1, \{i, 1, Anum\}\right]$$

```
In[•]:= gsETk;
```

In[•]:= $$gsETkM = (1 / Anum) \sum_{i=1}^{Anum} gsETk[\![i]\!]$$

Out[•]=

0.600409

*In[•]:=*

```
gsETkMErr = (gsETkM - gsu) / gsu
```

*Out[•]=*

```
0.
```

##### EB plots of VPD and Temperature across areoles

*In[•]:=*

```
pvpd = ListPlot[VPDk, PlotStyle → clist〚State〛]
```

*Out[•]=*

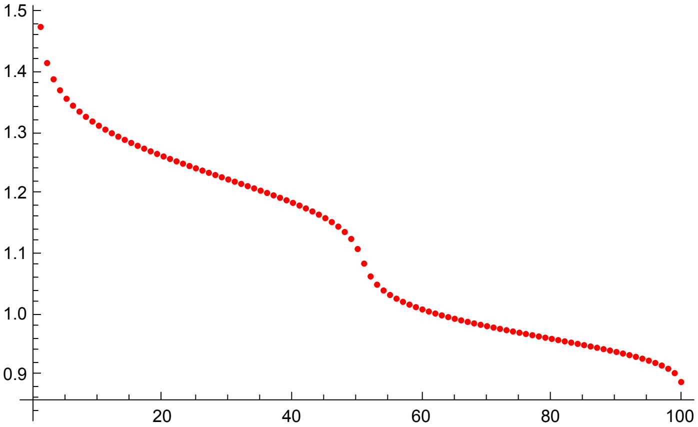


*In[•]:=*

```
pTk = ListPlot[Tk - 273.15, PlotStyle → clist〚State〛]
```

*Out[•]=*

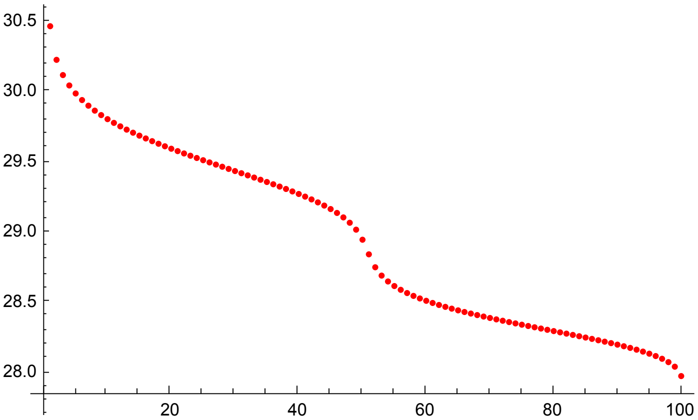


#### Find Ohmic Equivalent terms as observed by gas exchange (assuming here than ct, ctk=0 so all fluxes over upper surface only.)

*In[•]:=*

```
AkGT = Total[Aktot];
(* Gas ex measures total CO2 flux into leaf: for some experiments lower
   is net zero aso thia represents total CO2 into upper surface *)
```

##### Ohmic model ci,u based on observed upper surface gx (AkGT, gsET)

```
In[●]:= Ocui = cu - 1.6 AkGT / gsET /. cu → calist〚8〛
Out[●]=
        0.000327698
```

#### Areole (true) ci measures and aggregates (mean across areoles ))

```
In[●]:= ciukM = Total[ciUk] / Anum;

In[●]:= cilkM = Total[ciLk] / Anum;

In[●]:= McckM = Total[cckM] / Anum ;(* mean of cc's across areoles *)

In[●]:= McikM = Total[cikM] / Anum; (* mean of average ci's across areoles *)

In[●]:= dcikM = Total[dcik] / Anum; (* average dci across all areoles *)

In[●]:= Mgmk = AkGT / (McikM - McckM)
Out[●]=
        0.2

In[●]:= Mgiasck = AkGT / (3 (ciukM - McikM))
Out[●]=
        1.57031

In[●]:= MgmkErr = (gm - Mgmk) / gm;
        MgiasckErr = (giasc - Mgiasck) / giasc;
```

##### Inverse modeling of Ohmic avg ci, ciu, cc from true FM fed A averaged across leaf surface and true gm, giasc compared to areole mean quantities:<br>Expected to hold for all sims (Check) as products of areole specific properties with constants (gm, giasc) should be well-behaved.

```
In[●]:= MccAv = cc /. FindRoot[AkGT == Av, {cc, McckM}]
Out[●]=
        0.000192731

In[●]:= MciAv = MccAv + AkGT / gm
Out[●]=
        0.000309764

In[●]:= MciAVErr = 100 (McikM - MciAv) / McikM
Out[●]=
        0.366912
```

```
In[•]:= MciuAv = MciAv + AkGT / (3 giasc)
Out[•]=
        0.000314733

In[•]:= MciuAvErr = 100 (ciukM - MciuAv) / ciukM
Out[•]=
        0.361141
```

##### Ohmic gm inference based on current observed gias,c AkGT and inverted FM to get Ohmic cc (MccAv)

```
In[•]:= Ogm = AkGT / (Ocui - MccAv)
Out[•]=
        0.173425
```

##### Ohmic errors relative to true areole means: This comparison is valid if areole means behave well above

```
In[•]:= ciUErr = 100 (ciukM - Ocui) / ciukM
            (* Percent error of upper ci calculated gas ex vs true areole mean value *)
Out[•]=
        -3.74338

In[•]:= gsuErr = 100 (gsu - (1.6 AkGT / (cu - MciuAv))) / gsu /.
          cu → calist⟦8⟧ (* Percent error in GX Ob gsET relative to corrected
            value that gives Fm expected value of ci in OHmic calculation. *)
Out[•]=
        26.8476

In[•]:= gsErr = 100 (gsET - gsu) / gsu (* Error in apparent gsET vs true gsu *)
Out[•]=
        -13.7301

In[•]:= OgmErr = 100 (gm - Ogm) / gm
Out[•]=
        13.2875
```

#### Plot A/ci results

```
In[•]:= fmcc = 10^-6 Table[10 i, {i, 1, 40}];

In[•]:= fmA = Av /. cc → fmcc;

In[•]:= fmAcc = Transpose[{fmcc, fmA}];
        fmAccP = ListPlot[fmAcc, PlotStyle → Black, Joined → True];
        (* True Farquhar model A/ci relation at areole scale *)
```

```
In[•]:= OcuiP = ListPlot[{{Ocui, AkGT}}, PlotStyle → Blue]; (* gas x cui *)

In[•]:= McckMP = ListPlot[{{McckM, AkGT}}, PlotStyle → Green];
        (* Measured A vs actual mean areole average ci*)

In[•]:= MccAvP = ListPlot[{{MccAv, AkGT}}, PlotStyle → Black];
        (* Measured A vs FM Av inverse cc*)

In[•]:= Show[McckMP, MccAvP] (*Black dot should cover green dot*)
```

*Out[•]=*

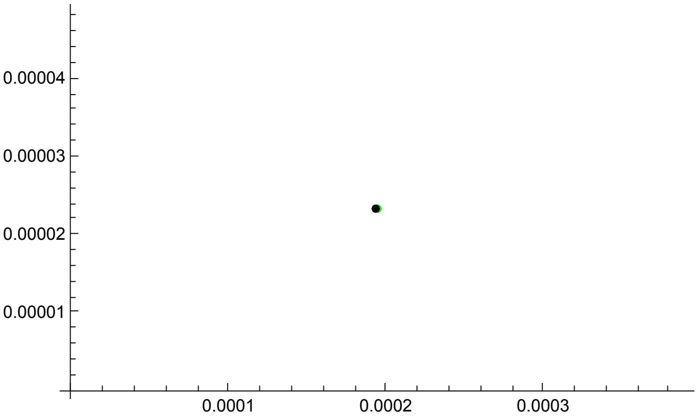


```
In[•]:= Show[fmAccP, OcuiP, MccAvP] (* Black is Fm cc, Blue dot is GX value ciu *)
```

*Out[•]=*

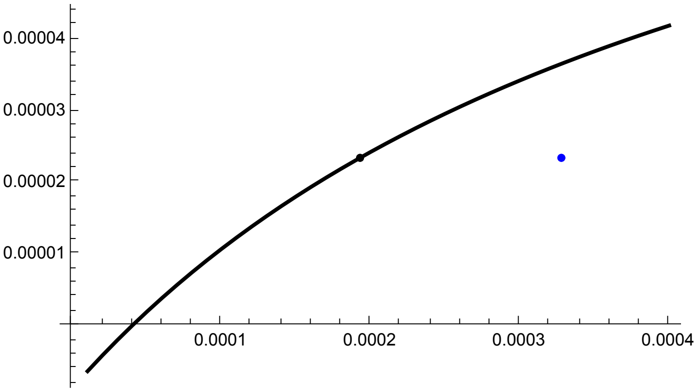


#### Scaled A/ci curves at areole scale: ‘acik’ is areole avg ci and A from solution so should follow FM; aciUk is ciU vs sum of upper and lower fluxes (should be equal to Aksol).

```
In[•]:= Acik = Transpose[{10^6 cikM, 10^6 Aksol}];
        AciUk = Transpose[{10^6 ciUk, 10^6 Anum Aktot}];
        AUciUk = Transpose[{10^6 ciUk, 10^6 Anum AUksol}];

In[•]:= AcikP = ListPlot[Acik, PlotStyle → {Red, Thick}];

In[•]:= AciUkP = ListPlot[AciUk, PlotStyle → {Blue, Thick}];
```

```
In[•]:= AUciUkP = ListPlot[AUciUk, PlotStyle → {Magenta, Thick}];
```

```
In[•]:= scfmAci = Transpose[{10^6 fmcc, 10^6 fmA}];
        scfmAciP = ListPlot[scfmAci, PlotStyle → {Black, Thick}, Joined → True];
        (* True Farquhar model A/ci relation at areole scale *)
```

```
In[•]:= scOcuiP = ListPlot[{{10^6 Ocui, 10^6 AkGT}},
           PlotStyle → Blue, PlotMarkers → "OpenMarkers"]; (* gas x cui *)
```

```
In[•]:= Show[scfmAciP, AUciUkP, AciUkP, AcikP, scOcuiP, PlotRange → All, AxesOrigin → {0, 0},
         AxesStyle → Directive[Black, 28], ImageSize → 600, AspectRatio → 1]
```

```
Out[•]=
```

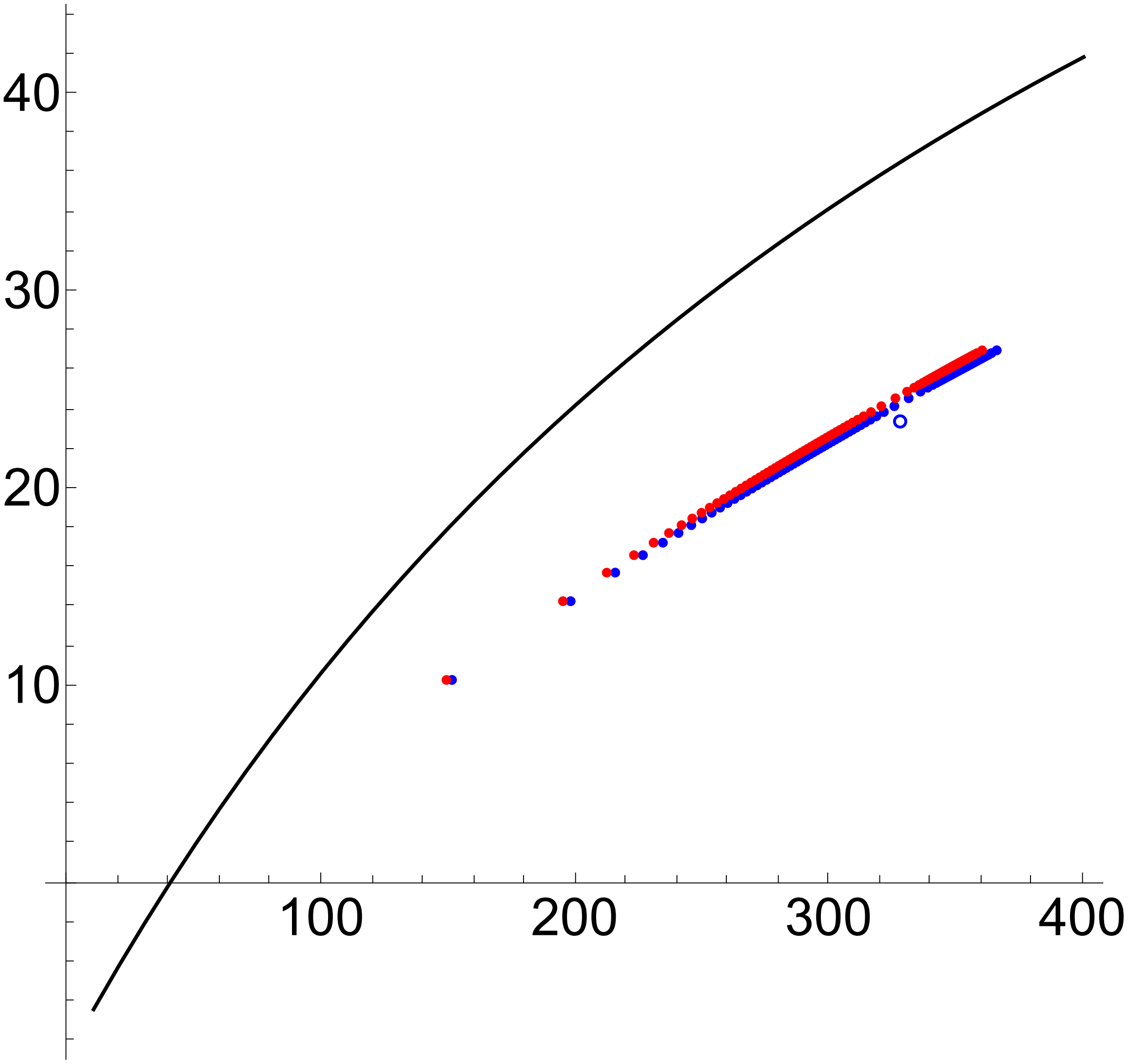


#### Build A Ociu curve from all solutions

```
In[•]:= sol〚1〛;
```

*In[•]:=*

```
AllOcui = Table[0, Length[calist]];

AllAkGT = Table[0, Length[calist]];
```

*In[•]:=*

```
Do[ca = calist⟦j⟧;
  Aksol = Ak /. sol⟦j⟧ /. cu → calist⟦j⟧;
  fcsol = fc /. sol⟦j⟧ /. cu → calist⟦j⟧;
  ciUk = fcsol /. z → 0 /. cu → calist⟦j⟧;
  ciLk = fcsol /. z → L /. cu → calist⟦j⟧;
  clow = cl /. sol⟦j⟧ /. cu → calist⟦j⟧;
  AkGT = Total[Aksol] / Anum;
  Ocui = cu - 1.6 AkGT / (gsET) (* Ohmic upper ci*) /. cu → calist⟦j⟧;
  AllOcui⟦j⟧ = Ocui;
  AllAkGT⟦j⟧ = AkGT;
  OAciu = Transpose[{AllOcui, AllAkGT}], {j, 1, Length[calist]}];
```

*In[•]:=*

```
OAciuP = ListPlot[OAciu, PlotStyle → Blue, Joined → True];
(* State 1 ref curve gasx cui *)
```

Black line is Farquhar model and areole scale true relation, Red is gas ex A/ci based on Ohmic ci_avg using Ogiasc, Blue is Ohmic A/ciu.

*In[•]:=*

```
Show[OAciuP, fmAccP, PlotRange → All]
```

*Out[•]=*

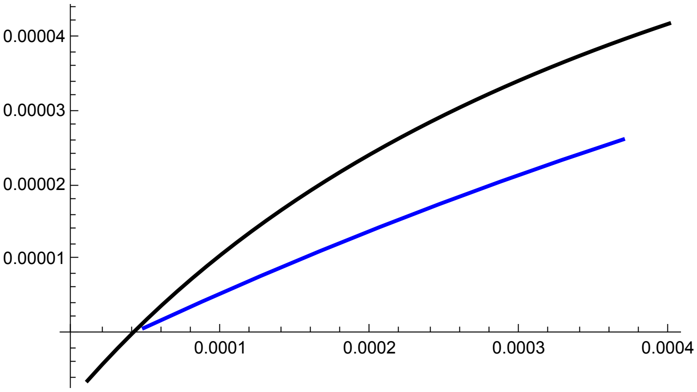



*In[•]:=*

```
Egs = gsu;
```

*In[•]:=*

#### Accumulate Plots: avgciAciP and ciAciP are state 1 ref curves

*In[•]:=*

```
ToExpression["OAciuP" <> ToString[Evaluate[State]] <> " = OAciuP "];
(* Aciu curve from state of choice BLUE *)
ToExpression["fmAccP" <> ToString[Evaluate[State]] <> " = fmAccP "];
(* Aci curve Farquhar model for kth areole ci, BLACK *)
ToExpression["OcuiP" <> ToString[Evaluate[State]] <> " = OcuiP "];
(*Point data: A vs  Ohmic (gas ex) upper  ci, BLUE *)
ToExpression["McckMP" <> ToString[Evaluate[State]] <> " = McckMP "];
(*Point data: A vs true mean areole avg ci, GREEN *)
ToExpression["MccAvP" <> ToString[Evaluate[State]] <> " = MccAvP "];
(*Point data: A vs FM Av inverse ci, BLACK *)
ToExpression["p" <> ToString[Evaluate[State]] <> " = p "];
(* Upper pdf distribution gs *)
ToExpression["pd" <> ToString[Evaluate[State]] <> " = pd "];
(* Lower pdf distribution gs *)
ToExpression["pu" <> ToString[Evaluate[State]] <> " = pu "];
(* Upper areole distribution gs *)
ToExpression["pl" <> ToString[Evaluate[State]] <> " = pl "];
(* Lower areole distribution gs *)
ToExpression["pT" <> ToString[Evaluate[State]] <> " = pT "];
ToExpression["pvpd" <> ToString[Evaluate[State]] <> " = pvpd "];
ToExpression["pTk" <> ToString[Evaluate[State]] <> " = pTk "];
```

##### Accumulate Data

*In[•]:=*

```
ToExpression["gmd" <> ToString[Evaluate[State]] <> " = gmd "];
ToExpression["ɣtd" <> ToString[Evaluate[State]] <> " = ɣtd "];
ToExpression["AkGT" <> ToString[Evaluate[State]] <> " = AkGT "];
ToExpression["Egs" <> ToString[Evaluate[State]] <> " = Egs "];
ToExpression["gsET" <> ToString[Evaluate[State]] <> " = gsET "];
ToExpression["VPDM" <> ToString[Evaluate[State]] <> " = VPDM "];
ToExpression["LFA" <> ToString[Evaluate[State]] <> " = LFA "];
ToExpression["LFAErr" <> ToString[Evaluate[State]] <> " = LFAErr "];
ToExpression["ciUErr" <> ToString[Evaluate[State]] <> " = ciUErr "];
ToExpression["gsuErr" <> ToString[Evaluate[State]] <> " = gsuErr "];
ToExpression["NRMSEU" <> ToString[Evaluate[State]] <> " = NRMSEU "];
ToExpression["RMSEU" <> ToString[Evaluate[State]] <> " = RMSEU "];
ToExpression["OgmErr" <> ToString[Evaluate[State]] <> " = OgmErr "];
ToExpression["MgmkErr" <> ToString[Evaluate[State]] <> " = MgmkErr "];
ToExpression["MgiasckErr" <> ToString[Evaluate[State]] <> " = MgiasckErr"];
ToExpression["gsuErr" <> ToString[Evaluate[State]] <> " = gsuErr"];
ToExpression["gsErr" <> ToString[Evaluate[State]] <> " = gsErr"];
```

### 5. Create bimodal distribution of stomatal conductances as function of instances on y axis

##### Specify upper and lower gs distributions (normalized to leaf area), alignment (1,0), and # of areoles for discretization (Anum)

*In[•]:=*

```
State = 5;
align = alignlist〚State〛;
(* set alighment to 1 for upper low matched to lower low gs,
or 0 for upper low matched to lower high gs *)
(* number of areoles *)
```

*In[•]:=*

```
ToExpression["ɣu=" <> "Dsu" <> ToString[Evaluate[State]]]
```

*Out[•]=*

$$0.997356\, e^{-12.5\,(-1+x)^2} + 3.98942\, e^{-200.\,(-0.2+x)^2}$$

*In[•]:=*

```
ToExpression["ɣl=" <> "Dsl" <> ToString[Evaluate[State]]]
```

*Out[•]=*

$$2.65962\, e^{-22.2222\,(-0.6+x)^2}$$

##### Find normalization condition: Laisk eq 4 such that y axis is proportion of all

#### stomata/leaf area characterized by that conductance value given by the x axis

*In[•]:=* $\textbf{norm} = \textbf{Re}\left[\int_0^\infty \gamma u \, dx\right]$

*Out[•]=*

0.999984

*In[•]:=* $\gamma un = \gamma u \,/\, \text{norm}$

*Out[•]=*

$$1.00002 \left(0.997356 \, e^{-12.5 \, (-1+x)^2} + 3.98942 \, e^{-200. \, (-0.2+x)^2}\right)$$

*In[•]:=* $\textbf{Re}\left[\int_0^\infty \gamma un \, dx\right]$

*Out[•]=*

1.

*In[•]:=*

```
p = Plot[γun, {x, 0, xrange}, PlotRange → All, PlotStyle → {clist〚State〛, Thick}]
```

*Out[•]=*

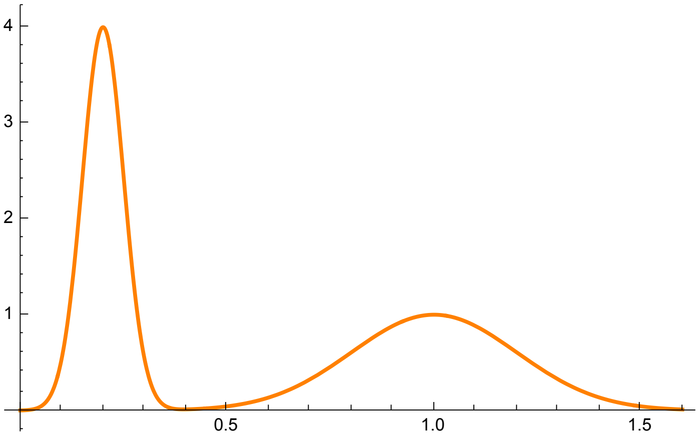


#### What is the mean values of this distribution of conductances?

*In[•]:=* $\textbf{gsu} = \textbf{Re}\left[\int_0^\infty \gamma un \; x \, dx\right]$

*Out[•]=*

0.60001

#### Try to discretize gs; first find the bounding gs values from low to high that describe equal fractions of leaf area

*In[•]:=*

```
Clear[y]
```

*In[•]:=*

```
gint = Table[0, Anum];
```

*In[•]:=*

```
areole = Table[0, Anum];
```

```
In[•]:= Do[sol = NSolve[∫_0^y γun ⅆx == i / Anum, y, Reals];
         areole〚i〛 = i / Anum - (i - 1) / Anum;
         y = y /. sol;
         gint〚i〛 = y〚1〛;
         Clear[y], {i, 1, Anum - 1}]
```

```
In[•]:= SolL = NSolve[∫_0^y γun ⅆx == .99999, y, Reals]
Out[•]=
        {{y → 1.8215}}
```

```
In[•]:= yL = y /. SolL
Out[•]=
        {1.8215}
```

```
In[•]:= gint〚Anum〛 = yL〚1〛
Out[•]=
        1.8215
```

Find the average value of gs for each of these intervals and add cuticular conductance in parallel

```
In[•]:= gdisc = Table[0, Length[gint]];
```

```
In[•]:= gdisc〚1〛 = ctk + Re[∫_0^gint〚1〛 γun x ⅆx]
Out[•]=
        0.000791218
```

```
In[•]:= Do[gdisc〚i〛 = ctk + Re[∫_gint〚i-1〛^gint〚i〛 γun x ⅆx], {i, 2, Anum}]
```

gdisc are the average conductances for each equal area patch of areole (1/L): sum them up to find the global average (equal weights add to 1)

```
In[•]:= ∑_{i=1}^{Anum} gdisc〚i〛
Out[•]=
        0.599991
```

---

### Lower surface

Try to discretize gs; first find the bounding gs values from low to high that describe equal fractions of leaf area

```
In[•]:= Clear[y]

In[•]:= gintl = Table[ctk, Anum];

In[•]:= areole = Table[0, Anum];
```

##### Find the average value of gs for each of these intervals

```
In[•]:= gdiscl = Table[ctk, Length[gint]];
```

##### gdisc are the average conductances for each equal area patch of areole (1/L): sum them up to find the global average (equal weights add to 1)

In[•]:=

$$\text{gsu} = \sum_{i=1}^{\text{Anum}} \text{gdisc}⟦i⟧\ ;$$

In[•]:=

$$\text{gsl} = \sum_{i=1}^{\text{Anum}} \text{gdiscl}⟦i⟧$$

```
Out[•]=
        0.
```

##### Plot areole by areole conductances: upper, lower total (in parallel for CO2 uptake, not inert gas transport)

```
In[•]:= pu = ListPlot[Anum * gdisc, PlotStyle → clist⟦State⟧];

In[•]:= pl = ListPlot[Anum * gdiscl, PlotStyle → clist⟦State⟧];

In[•]:= gdiscT = Table[0, Anum];

In[•]:= Do[gdiscT⟦i⟧ = Anum (gdisc⟦i⟧ + gdiscl⟦i⟧), {i, 1, Anum}]

In[•]:= pT = ListPlot[gdiscT, PlotStyle → clist⟦State⟧];
```

##### Describe normalized dispersion of areole conductances around mean for upper surface

```
In[•]:= sqergsu = Table[0, Anum];

In[•]:= Do[sqergsu⟦i⟧ = (Anum gdisc⟦i⟧ - gsu)^2, {i, 1, Anum}]

In[•]:= RMSEU = Sqrt[Total[sqergsu] / Anum];

In[•]:= NRMSEU = RMSEU / gsu;
```

---

### Calculations of areole by areole

#### As vcmax is scaled to whole leaf, need to solve each areole as if it were a whole leaf: gs is re-normalized to whole leaf by Anum, and when totaling Ak to find gas exchange observed value (whole leaf) divide total by Anum.

#### Declare variables

*In[•]:=*

```
Ak = Table[Symbol["A" <> ToString[i]], {i, Anum}];
```

*In[•]:=*

```
Avk = Table[0, Length[Anum]];
```

*In[•]:=*

```
solk = Table[0, Anum];
ciUk = Table[0, Anum];
ciLk = Table[0, Anum];
AUk = Table[0, Anum];
ALk = Table[0, Anum];
At = Table[Atot, Length[Ak]];
Aktot = Table[0, Anum];
lowA = Table[0, Anum];
highA = Table[0, Anum];
avgc = Table[0, Anum];
cck = Table[0, Anum];
fc = Table[0, Anum];
sol = Table[0, Length[calist]]
```

*Out[•]=*

```
{0, 0, 0, 0, 0, 0, 0, 0, 0}
```

#### Create a table of areole solutions to be solved for individual Aks and cl given stomatal distributions and cu.

*In[•]:=*

```
Do[fc〚i〛 = c[Anum gdisc〚i〛, Anum gdiscl〚i〛, Ak〚i〛], {i, 1, Anum}]
(* At this point Ak is a list of variables A1,A2...A100 *)
```

*In[•]:=*

```
fc;
```

#### Find expressions (using true conductances) for avg ci and cc,k to feed into Farquhar model to find areole specific A (Ak)

*In[•]:=*

$$\text{avgc} = \frac{1}{L} \int_0^L \text{fc} \, dz;$$

*In[•]:=*

```
cck = avgc - Ak / gm;
```

#### Find expressions for fluxes of CO2 from each areole as functions of Ak and cl

*In[•]:=* $\text{lowA} = -\frac{\phi\, \text{cD}}{1.6\, \tau}\, \partial_z\, \text{fc} \;/.\; z \to L;$

*In[•]:=* $\text{highA} = -\frac{\phi\, \text{cD}}{1.6\, \tau}\, \partial_z\, \text{fc} \;/.\; z \to 0;$

#### Find expressions for Farquhar model A for each areole Avk from avg ci expressions as functions of Ak and cl and start equation list with constraint all lower fluxes sum to zero

```
In[•]:= Avk = Av /. cc → cck;

In[•]:= EQlist = Table[0, Anum + 1];

In[•]:= EQlist〚1〛 = cl == cu;

In[•]:= EQlist;
```

#### Add equalities between Farquhar model total assimilation per areole ‘Avk’ and total flux across upper and lower surfaces ‘highA-lowA’ (note sign convention: lower out is positive)

```
In[•]:= Do[ EQlist〚i + 1〛 = Avk〚i〛 == highA〚i〛 - lowA〚i〛, {i, 1, Anum}]
        seeds = Table[0, Anum + 1];

In[•]:= seeds〚1〛 = Transpose[{cl, cu}];

In[•]:= Aseed = Transpose[{Ak, At}];

In[•]:= Do[seeds〚i + 1〛 = Aseed〚i〛, {i, 1, Anum}];
```

#### Find solution to system for areole specific Ak and cu.<br>Loop through all ca values for A/ci curve, setting cu to ca and then solving system and building table of solutions for each ca.

```
In[•]:= seeds;

In[•]:= Do[ca = calist〚j〛;
         EQlistcu = EQlist /. cu → calist〚j〛;
         seedscu = seeds /. cu → calist〚j〛;
         sol〚j〛 = FindRoot[EQlistcu, seedscu, MaxIterations → 200], {j, 1, Length[calist]}]
```

##### Pull out particular solutions at ca=400 ‘calist[[8]]’ for all areole assimilation rates ‘Ak’ and and all areole ci gradients ‘fc.’

```
In[•]:= Aksol = Ak /. sol〚8〛 /. cu → calist〚8〛;

In[•]:= fcsol = fc /. sol〚8〛 /. cu → calist〚8〛;
```

##### Find upper and lower ci cl

```
In[•]:= ciUk = fcsol /. z → 0 /. cu → calist〚8〛;

In[•]:= ciLk = fcsol /. z → L /. cu → calist〚8〛;

In[•]:= clow = cl /. sol〚8〛 /. cu → calist〚8〛;

In[•]:= dcik = (ciUk - ciLk); (* dci for each areole *)
```

##### Find areole scale fluxes (pos is inward: sum for each leaf surface and add for total A) from cu=400 sol

```
In[•]:= Do[AUk〚i〛 = gdisc〚i〛/1.6 (cu - ciUk〚i〛), {i, 1, Anum}]

In[•]:= Do[ALk〚i〛 = gdiscl〚i〛/1.6 (clow - ciLk〚i〛), {i, 1, Anum}]

In[•]:= Do[Aktot〚i〛 = AUk〚i〛 + ALk〚i〛 /. cu → calist〚8〛, {i, 1, Anum}]
```

#### Check solution conserves CO2

##### Find average ci and cc in each individual areole

```
In[•]:= cikM = avgc /. sol〚8〛 /. cu → calist〚8〛;
        cckM = cikM - Aksol / gm;
```

##### Find A for each areole based on avg cc and Av Farquhar model (should match Ak as used avg cc to drive areole model)

```
In[•]:= AvkMcc = 10^6 Av /. cc → cckM /. cu → calist〚8〛; (* areole scale Farquhar model *)
```

##### Find totals at leaf level for different representations of total A

```
In[•]:= 10^6 Total[Aksol] / Anum (* Areole  solutions for Ak *)

Out[•]=
        22.3206
```

```
In[•]:= 10^6 Total[Aktot] (* Sum upper and lower CO2 fluxes for each areole *)
Out[•]=
        22.3206

In[•]:= Total[AvkMcc] / Anum
         (* Areole scale Farquahr model mean, should be exactly Aktot *)
Out[•]=
        22.3206

In[•]:= 10^6 Av /. cc → Total[cckM] / Anum
           (* Farquhar model inverted at leaf scale based on average areole mean ci *)
Out[•]=
        22.5532
```

#### Check upper and lower individual areole fluxes of CO2:

```
In[•]:= AUksol = Table[0, Anum];
        ALksol = Table[0, Anum];
        Do[AUksol〚i〛 = gdisc〚i〛/1.6 (cu - ciUk〚i〛) /. cu → calist〚8〛, {i, 1, Anum}];
        Do[ALksol〚i〛 = gdiscl〚i〛/1.6 (clow - ciLk〚i〛), {i, 1, Anum}];
        AUksol 10^6 Anum;
        ALksol 10^6 Anum;
        (AUksol + ALksol) 10^6 Anum;
        Total[ALksol] (* Expected value zero *)

Out[•]=
        0.
```

#### Energy balance at areole scale: simple balance of dominant terms: absorbed radiation, sensible and latent heat: RN=H+$\lambda$E. As the areole heats up, driving force increases but so does H, leading to inhomogenous Ek.

```
In[•]:= ETk = Table[0, Anum];

In[•]:= dXk = Table[0, Anum];
        VPDk = Table[0, Anum];
        Tk = Table[0, Anum];
        RNk = Table[RN, Anum]; (* solving energy balance on leaf area basis *)

In[•]:= H = Table[0, Anum];
```

```
In[•]:= Do[Tk⟦i⟧ = Tl /. FindRoot[
     RNk⟦i⟧ == (λ (1 / (Anum gdisc⟦i⟧) + δ / cD) ^ -1) (χ[1, Tl] - χa) + 2 kvh / δ (Tl - Ta),
     {Tl, Ta}, MaxIterations → 200], {i, 1, Anum}]
```

```
In[•]:= Tk - 273.15
Out[•]=
{30.3953, 30.2611, 30.2034, 30.1635, 30.1324, 30.1065, 30.0842, 30.0643, 30.0464,
 30.0299, 30.0146, 30.0003, 29.9867, 29.9738, 29.9615, 29.9496, 29.9382,
 29.9271, 29.9163, 29.9058, 29.8954, 29.8853, 29.8753, 29.8654, 29.8556,
 29.8459, 29.8362, 29.8266, 29.8169, 29.8072, 29.7975, 29.7877, 29.7777,
 29.7676, 29.7574, 29.7469, 29.7361, 29.725, 29.7135, 29.7015, 29.6889, 29.6755,
 29.6613, 29.6458, 29.6288, 29.6095, 29.5871, 29.5594, 29.5212, 29.4438,
 28.9452, 28.744, 28.6615, 28.6064, 28.5644, 28.5301, 28.5009, 28.4754, 28.4526,
 28.4319, 28.4129, 28.3952, 28.3787, 28.363, 28.3482, 28.3341, 28.3205, 28.3075,
 28.2949, 28.2827, 28.2707, 28.2591, 28.2477, 28.2366, 28.2256, 28.2147,
 28.2039, 28.1933, 28.1827, 28.1721, 28.1615, 28.1509, 28.1402, 28.1294,
 28.1185, 28.1074, 28.0961, 28.0845, 28.0726, 28.0603, 28.0474, 28.0339,
 28.0195, 28.0041, 27.9873, 27.9685, 27.9468, 27.9203, 27.8844, 27.8115}
```

```
In[•]:= Ta - 273.15
Out[•]=
28.31
```

```
In[•]:= Do[dXk⟦i⟧ = (χ[1, Tk⟦i⟧] - χa), {i, 1, Anum}];
```

```
In[•]:= dXk
Out[•]=
{0.0143945, 0.0140647, 0.0139235, 0.0138262, 0.0137504, 0.0136875, 0.0136332,
 0.013585, 0.0135415, 0.0135016, 0.0134646, 0.0134299, 0.0133971, 0.013366,
 0.0133362, 0.0133077, 0.0132801, 0.0132533, 0.0132273, 0.013202, 0.0131771,
 0.0131527, 0.0131287, 0.013105, 0.0130815, 0.0130582, 0.013035, 0.0130119,
 0.0129888, 0.0129656, 0.0129423, 0.0129188, 0.012895, 0.0128709, 0.0128464,
 0.0128213, 0.0127956, 0.0127691, 0.0127417, 0.0127131, 0.0126831, 0.0126514,
 0.0126175, 0.0125807, 0.0125403, 0.0124948, 0.0124416, 0.0123761, 0.0122859,
 0.0121037, 0.010947, 0.0104887, 0.010302, 0.0101778, 0.0100834, 0.0100065,
 0.00994119, 0.00988411, 0.00983316, 0.00978695, 0.00974452, 0.00970516,
 0.00966833, 0.00963362, 0.00960071, 0.00956933, 0.00953927, 0.00951034,
 0.0094824, 0.00945531, 0.00942896, 0.00940326, 0.0093781, 0.00935341, 0.00932912,
 0.00930515, 0.00928145, 0.00925793, 0.00923456, 0.00921125, 0.00918796,
 0.00916461, 0.00914114, 0.00911747, 0.00909352, 0.00906921, 0.00904442,
 0.00901905, 0.00899294, 0.00896593, 0.00893779, 0.00890824, 0.0088769, 0.00884325,
 0.00880653, 0.00876555, 0.00871827, 0.00866071, 0.00858275, 0.00842498}
```

```
In[•]:= Do[ETk⟦i⟧ = dXk⟦i⟧ ((1 / (Anum gdisc⟦i⟧) + δ / cD) ^ -1), {i, 1, Anum}]
```

*In[•]:=* `ETk;`

*In[•]:=* `λE = λ ETk;`

*In[•]:=* `Do[H⟦i⟧ = 2 kvh / δ (Tk⟦i⟧ - Ta), {i, 1, Anum}]`

*In[•]:=* `H;`

*In[•]:=* `Do[VPDk⟦i⟧ = dXk⟦i⟧ Patm 10^-3, {i, 1, Anum}]`

*In[•]:=*
$$dXM = (1 / Anum) \sum_{i=1}^{Anum} dXk⟦i⟧$$

*Out[•]=*

0.0112383

*In[•]:=*
$$VPDM = (1 / Anum) \sum_{i=1}^{Anum} VPDk⟦i⟧$$

*Out[•]=*

1.13844

*In[•]:=*
$$ETM = (1 / Anum) \sum_{i=1}^{Anum} ETk⟦i⟧$$

*Out[•]=*

0.0042501

*In[•]:=*
$$gsET = \left(\frac{dXM}{ETM} - \frac{\delta}{cD}\right)\text{^}-1$$

*Out[•]=*

0.466365

*In[•]:=* `gsu - gsET`

*Out[•]=*

0.133626

#### Check that calculation of gs from E and dX at areole level unbiased

*In[•]:=* `gsETk = Table[0, Anum];`

*In[•]:=*
$$Do\left[gsETk⟦i⟧ = \left(\frac{dXk⟦i⟧}{ETk⟦i⟧} - \frac{\delta}{cD}\right)\text{^}-1, \{i, 1, Anum\}\right]$$

*In[•]:=* `gsETk;`

*In[•]:=*
$$gsETkM = (1 / Anum) \sum_{i=1}^{Anum} gsETk⟦i⟧$$

*Out[•]=*

0.599991

```
In[•]:= gsETkMErr = (gsETkM - gsu) / gsu
Out[•]=
        0.
```

##### EB plots of VPD and Temperature across areoles

```
In[•]:= pvpd = ListPlot[VPDk, PlotStyle → clist〚State〛]
Out[•]=
```

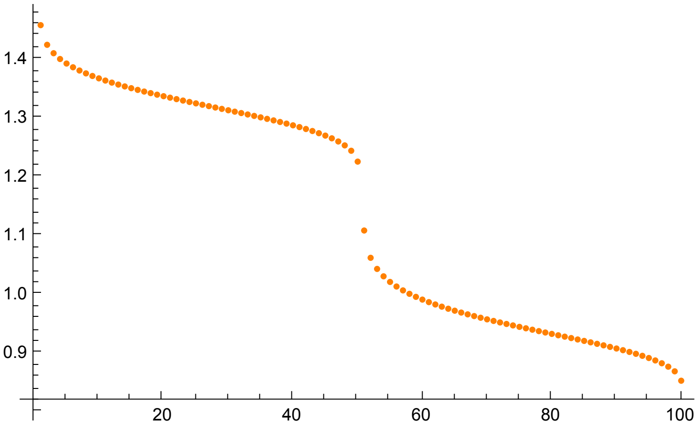


```
In[•]:= pTk = ListPlot[Tk - 273.15, PlotStyle → clist〚State〛]
Out[•]=
```

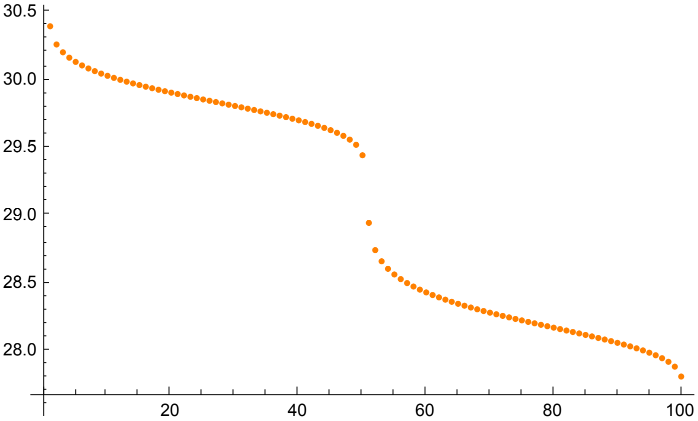


#### Find Ohmic Equivalent terms as observed by gas exchange (assuming here than ct, ctk=0 so all fluxes over upper surface only.)

```
In[•]:= AkGT = Total[Aktot];
        (* Gas ex measures total CO2 flux into leaf: for some experiments lower
           is net zero aso thia represents total CO2 into upper surface *)
```

##### Ohmic model ci,u based on observed upper surface gx (AkGT, gsET)

```
In[•]:= Ocui = cu - 1.6 AkGT / gsET /. cu → calist〚8〛
Out[•]=
        0.000323423
```

#### Areole (true) ci measures and aggregates (mean across areoles ))

```
In[•]:= ciukM = Total[ciUk] / Anum;

In[•]:= cilkM = Total[ciLk] / Anum;

In[•]:= McckM = Total[cckM] / Anum ;(* mean of cc's across areoles *)

In[•]:= McikM = Total[cikM] / Anum; (* mean of average ci's across areoles *)

In[•]:= dcikM = Total[dcik] / Anum; (* average dci across all areoles *)

In[•]:= Mgmk = AkGT / (McikM - McckM)
Out[•]=
        0.2

In[•]:= Mgiasck = AkGT / (3 (ciukM - McikM))
Out[•]=
        1.57031

In[•]:= MgmkErr = (gm - Mgmk) / gm;
        MgiasckErr = (giasc - Mgiasck) / giasc;
```

##### Inverse modeling of Ohmic avg ci, ciu, cc from true FM fed A averaged across leaf surface and true gm, giasc compared to areole mean quantities: Expected to hold for all sims (Check) as products of areole specific properties with constants (gm, giasc) should be well-behaved.

```
In[•]:= MccAv = cc /. FindRoot[AkGT == Av, {cc, McckM}]
Out[•]=
        0.000183609

In[•]:= MciAv = MccAv + AkGT / gm
Out[•]=
        0.000295212

In[•]:= MciAVErr = 100 (McikM - MciAv) / McikM
Out[•]=
        0.650341
```

```
In[•]:= MciuAv = MciAv + AkGT / (3 giasc)
Out[•]=
        0.00029995

In[•]:= MciuAvErr = 100 (ciukM - MciuAv) / ciukM
Out[•]=
        0.640134
```

##### Ohmic gm inference based on current observed gias,c AkGT and inverted FM to get Ohmic cc (MccAv)

```
In[•]:= Ogm = AkGT / (Ocui - MccAv)
Out[•]=
        0.159645
```

##### Ohmic errors relative to true areole means: This comparison is valid if areole means behave well above

```
In[•]:= ciUErr = 100 (ciukM - Ocui) / ciukM
           (* Percent error of upper ci calculated gas ex vs true areole mean value *)
Out[•]=
        -7.13534

In[•]:= gsuErr = 100 (gsu - (1.6 AkGT / (cu - MciuAv))) / gsu /.
          cu → calist〚8〛 (* Percent error in GX Ob gsET relative to corrected
            value that gives Fm expected value of ci in OHmic calculation. *)
Out[•]=
        40.5073

In[•]:= gsErr = 100 (gsET - gsu) / gsu (* Error in apparent gsET vs true gsu *)
Out[•]=
        -22.2713

In[•]:= OgmErr = 100 (gm - Ogm) / gm
Out[•]=
        20.1774
```

#### Plot A/ci results

```
In[•]:= fmcc = 10^-6 Table[10 i, {i, 1, 40}];

In[•]:= fmA = Av /. cc → fmcc;

In[•]:= fmAcc = Transpose[{fmcc, fmA}];
        fmAccP = ListPlot[fmAcc, PlotStyle → Black, Joined → True];
        (* True Farquhar model A/ci relation at areole scale *)
```

```
In[●]:= OcuiP = ListPlot[{{Ocui, AkGT}}, PlotStyle → Blue]; (* gas x cui *)

In[●]:= McckMP = ListPlot[{{McckM, AkGT}}, PlotStyle → Green];
        (* Measured A vs actual mean areole average ci*)

In[●]:= MccAvP = ListPlot[{{MccAv, AkGT}}, PlotStyle → Black];
        (* Measured A vs FM Av inverse cc*)

In[●]:= Show[McckMP, MccAvP] (*Black dot should cover green dot*)

Out[●]=
```

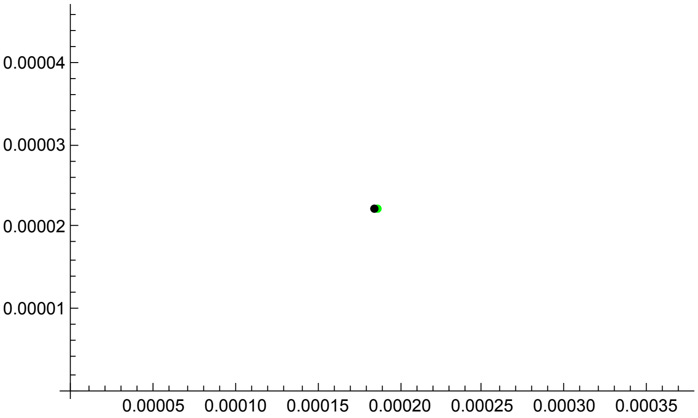



```
In[●]:= Show[fmAccP, OcuiP, MccAvP] (* Black is Fm cc, Blue dot is GX value ciu *)

Out[●]=
```

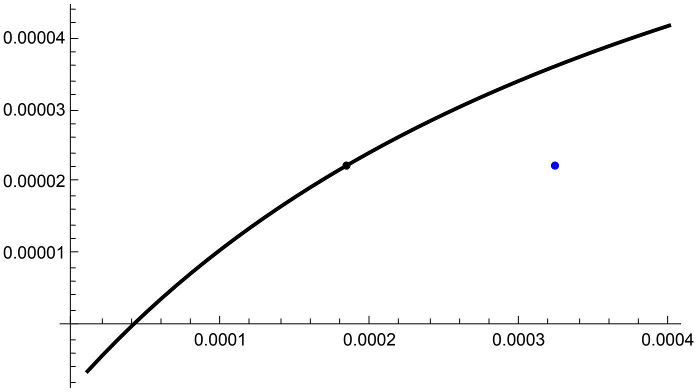



#### Scaled A/ci curves at areole scale: ‘acik’ is areole avg ci and A from solution so should follow FM; aciUk is ciU vs sum of upper and lower fluxes (should be equal to Aksol).

```
In[●]:= Acik = Transpose[{10^6 cikM, 10^6 Aksol}];
        AciUk = Transpose[{10^6 ciUk, 10^6 Anum Aktot}];
        AUciUk = Transpose[{10^6 ciUk, 10^6 Anum AUksol}];

In[●]:= AcikP = ListPlot[Acik, PlotStyle → {Red, Thick}];

In[●]:= AciUkP = ListPlot[AciUk, PlotStyle → {Blue, Thick}];
```

```
In[•]:= AUciUkP = ListPlot[AUciUk, PlotStyle → {Magenta, Thick}];

In[•]:= scfmAci = Transpose[{10^6 fmcc, 10^6 fmA}];
        scfmAciP = ListPlot[scfmAci, PlotStyle → {Black, Thick}, Joined → True];
        (* True Farquhar model A/ci relation at areole scale *)

In[•]:= scOcuiP = ListPlot[{{10^6 Ocui, 10^6 AkGT}},
           PlotStyle → Blue, PlotMarkers → "OpenMarkers"]; (* gas x cui *)

In[•]:= Show[scfmAciP, AUciUkP, AciUkP, AcikP, scOcuiP, PlotRange → All, AxesOrigin → {0, 0},
         AxesStyle → Directive[Black, 28], ImageSize → 600, AspectRatio → 1]

Out[•]=
```

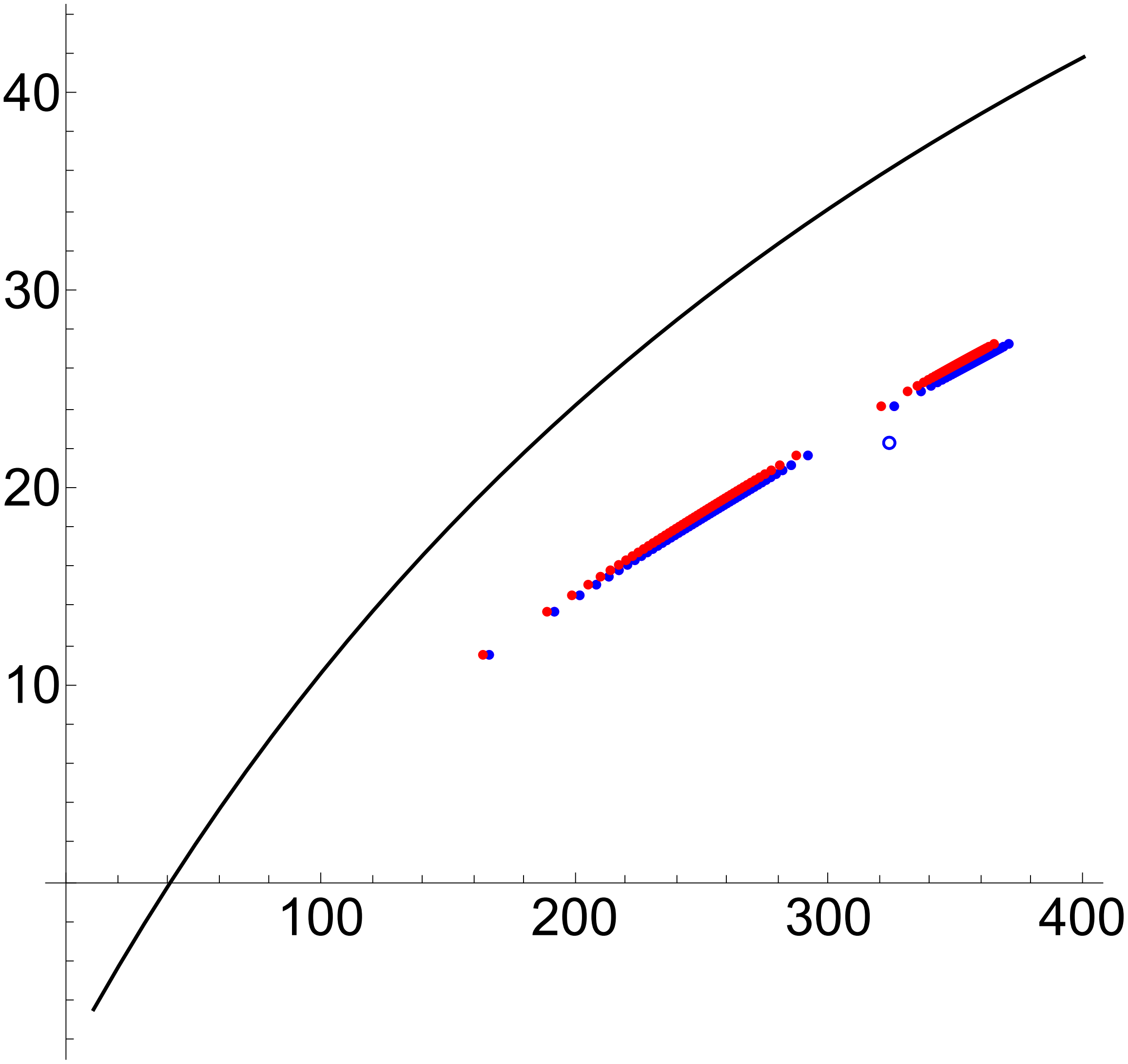



#### Build A Ociu curve from all solutions

```
In[•]:= sol〚1〛;
```

```
In[•]:= AllOcui = Table[0, Length[calist]];

        AllAkGT = Table[0, Length[calist]];
```

```
In[•]:= Do[ca = calist〚j〛;
          Aksol = Ak /. sol〚j〛 /. cu → calist〚j〛;
          fcsol = fc /. sol〚j〛 /. cu → calist〚j〛;
          ciUk = fcsol /. z → 0 /. cu → calist〚j〛;
          ciLk = fcsol /. z → L /. cu → calist〚j〛;
          clow = cl /. sol〚j〛 /. cu → calist〚j〛;
          AkGT = Total[Aksol] / Anum;
          Ocui = cu - 1.6 AkGT / (gsET) (* Ohmic upper ci*) /. cu → calist〚j〛;
          AllOcui〚j〛 = Ocui;
          AllAkGT〚j〛 = AkGT;
          OAciu = Transpose[{AllOcui, AllAkGT}], {j, 1, Length[calist]}];
```

```
In[•]:=
        OAciuP = ListPlot[OAciu, PlotStyle → Blue, Joined → True];
        (* State 1 ref curve gasx cui *)
```

Black line is Farquhar model and areole scale true relation, Red is gas ex A/ci based on Ohmic ci_avg using Ogiasc, Blue is Ohmic A/ciu.

```
In[•]:= Show[OAciuP, fmAccP, PlotRange → All]
```

```
Out[•]=
```

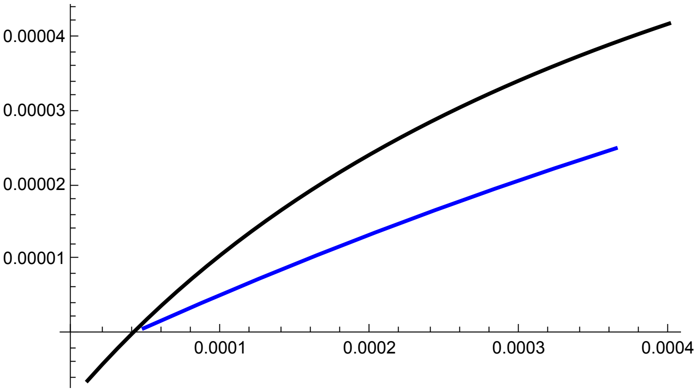


```
In[•]:= Egs = gsu;
```

```
In[•]:=
```

#### Accumulate Plots: avgciAciP and ciAciP are state 1 ref curves

*In[•]:=*

```
ToExpression["OAciuP" <> ToString[Evaluate[State]] <> " = OAciuP "];
(* Aciu curve from state of choice BLUE *)
ToExpression["fmAccP" <> ToString[Evaluate[State]] <> " = fmAccP "];
(* Aci curve Farquhar model for kth areole ci, BLACK *)
ToExpression["OcuiP" <> ToString[Evaluate[State]] <> " = OcuiP "];
(*Point data: A vs  Ohmic (gas ex) upper  ci, BLUE *)
ToExpression["McckMP" <> ToString[Evaluate[State]] <> " = McckMP "];
(*Point data: A vs true mean areole avg ci, GREEN *)
ToExpression["MccAvP" <> ToString[Evaluate[State]] <> " = MccAvP "];
(*Point data: A vs FM Av inverse ci, BLACK *)
ToExpression["p" <> ToString[Evaluate[State]] <> " = p "];
(* Upper pdf distribution gs *)
ToExpression["pd" <> ToString[Evaluate[State]] <> " = pd "];
(* Lower pdf distribution gs *)
ToExpression["pu" <> ToString[Evaluate[State]] <> " = pu "];
(* Upper areole distribution gs *)
ToExpression["pl" <> ToString[Evaluate[State]] <> " = pl "];
(* Lower areole distribution gs *)
ToExpression["pT" <> ToString[Evaluate[State]] <> " = pT "];
ToExpression["pvpd" <> ToString[Evaluate[State]] <> " = pvpd "];
ToExpression["pTk" <> ToString[Evaluate[State]] <> " = pTk "];
```

##### Accumulate Data

*In[•]:=*

```
ToExpression["gmd" <> ToString[Evaluate[State]] <> " = gmd "];
ToExpression["ɣtd" <> ToString[Evaluate[State]] <> " = ɣtd "];
ToExpression["AkGT" <> ToString[Evaluate[State]] <> " = AkGT "];
ToExpression["Egs" <> ToString[Evaluate[State]] <> " = Egs "];
ToExpression["gsET" <> ToString[Evaluate[State]] <> " = gsET "];
ToExpression["VPDM" <> ToString[Evaluate[State]] <> " = VPDM "];
ToExpression["LFA" <> ToString[Evaluate[State]] <> " = LFA "];
ToExpression["LFAErr" <> ToString[Evaluate[State]] <> " = LFAErr "];
ToExpression["ciUErr" <> ToString[Evaluate[State]] <> " = ciUErr "];
ToExpression["gsuErr" <> ToString[Evaluate[State]] <> " = gsuErr "];
ToExpression["NRMSEU" <> ToString[Evaluate[State]] <> " = NRMSEU "];
ToExpression["RMSEU" <> ToString[Evaluate[State]] <> " = RMSEU "];
ToExpression["OgmErr" <> ToString[Evaluate[State]] <> " = OgmErr "];
ToExpression["MgmkErr" <> ToString[Evaluate[State]] <> " = MgmkErr "];
ToExpression["MgiasckErr" <> ToString[Evaluate[State]] <> " = MgiasckErr"];
ToExpression["gsuErr" <> ToString[Evaluate[State]] <> " = gsuErr"];
ToExpression["gsErr" <> ToString[Evaluate[State]] <> " = gsErr"];
```

### 6. Create bimodal distribution of stomatal conductances as function of instances on y axis

##### Specify upper and lower gs distributions (normalized to leaf area), alignment (1,0), and # of areoles for discretization (Anum)

*In[•]:=*

```
State = 6;
align = alignlist〚State〛;
(* set alighment to 1 for upper low matched to lower low gs,
or 0 for upper low matched to lower high gs *)
(* number of areoles *)
```

*In[•]:=*

```
ToExpression["ɣu=" <> "Dsu" <> ToString[Evaluate[State]]]
```

*Out[•]=*

$$0.997356\, e^{-12.5\,(-1.1+x)^2} + 6.64904\, e^{-555.556\,(-0.1+x)^2}$$

*In[•]:=*

```
ToExpression["ɣl=" <> "Dsl" <> ToString[Evaluate[State]]]
```

*Out[•]=*

$$2.65962\, e^{-22.2222\,(-0.6+x)^2}$$

##### Find normalization condition: Laisk eq 4 such that y axis is proportion of all

#### stomata/leaf area characterized by that conductance value given by the x axis

*In[•]:=* $\text{norm} = \text{Re}\left[\int_0^\infty \gamma u \, dx\right]$

*Out[•]=*

0.999785

*In[•]:=* $\gamma un = \gamma u / \text{norm}$

*Out[•]=*

$$1.00021 \left(0.997356\, e^{-12.5\,(-1.1+x)^2} + 6.64904\, e^{-555.556\,(-0.1+x)^2}\right)$$

*In[•]:=* $\text{Re}\left[\int_0^\infty \gamma un \, dx\right]$

*Out[•]=*

1.

*In[•]:=*

```
p = Plot[γun, {x, 0, xrange}, PlotRange → All, PlotStyle → {clist〚State〛, Thick}]
```

*Out[•]=*

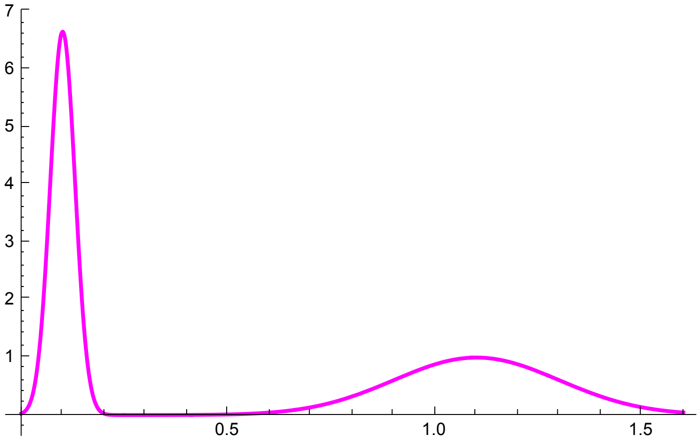


#### What is the mean values of this distribution of conductances?

*In[•]:=* $\text{gsu} = \text{Re}\left[\int_0^\infty \gamma un \, x \, dx\right]$

*Out[•]=*

0.60013

#### Try to discretize gs; first find the bounding gs values from low to high that describe equal fractions of leaf area

*In[•]:=*

```
Clear[y]
```

*In[•]:=*

```
gint = Table[0, Anum];
```

*In[•]:=*

```
areole = Table[0, Anum];
```

*In[•]:=*

```
Do[sol = NSolve[∫_0^y γun ⅆx == i / Anum, y, Reals];
 areole〚i〛 = i / Anum - (i - 1) / Anum;
 y = y /. sol;
 gint〚i〛 = y〚1〛;
 Clear[y], {i, 1, Anum - 1}]
```

*In[•]:=*

```
SolL = NSolve[∫_0^y γun ⅆx == .99999, y, Reals]
```

*Out[•]=*

```
{{y → 1.92151}}
```

*In[•]:=*

```
yL = y /. SolL
```

*Out[•]=*

```
{1.92151}
```

*In[•]:=*

```
gint〚Anum〛 = yL〚1〛
```

*Out[•]=*

```
1.92151
```

##### Find the average value of gs for each of these intervals and add cuticular conductance in parallel

*In[•]:=*

```
gdisc = Table[0, Length[gint]];
```

*In[•]:=*

```
gdisc〚1〛 = ctk + Re[∫_0^gint〚1〛 γun x ⅆx]
```

*Out[•]=*

```
0.00028365
```

*In[•]:=*

```
Do[gdisc〚i〛 = ctk + Re[∫_gint〚i-1〛^gint〚i〛 γun x ⅆx], {i, 2, Anum}]
```

##### gdisc are the average conductances for each equal area patch of areole (1/L): sum them up to find the global average (equal weights add to 1)

*In[•]:=*

$$\sum_{i=1}^{Anum} gdisc〚i〛$$

*Out[•]=*

```
0.600111
```

---

#### Lower surface

##### Try to discretize gs; first find the bounding gs values from low to high that describe equal fractions of leaf area

```
In[•]:= Clear[y]

In[•]:= gintl = Table[ctk, Anum];

In[•]:= areole = Table[0, Anum];
```

##### Find the average value of gs for each of these intervals

```
In[•]:= gdiscl = Table[ctk, Length[gint]];
```

##### gdisc are the average conductances for each equal area patch of areole (1/L): sum them up to find the global average (equal weights add to 1)

In[•]:= $$gsu = \sum_{i=1}^{Anum} gdisc[\![i]\!] \; ;$$

In[•]:= $$gsl = \sum_{i=1}^{Anum} gdiscl[\![i]\!]$$

Out[•]=

```
0.
```

##### Plot areole by areole conductances: upper, lower total (in parallel for CO2 uptake, not inert gas transport)

```
In[•]:= pu = ListPlot[Anum * gdisc, PlotStyle → clist〚State〛];

In[•]:= pl = ListPlot[Anum * gdiscl, PlotStyle → clist〚State〛];

In[•]:= gdiscT = Table[0, Anum];

In[•]:= Do[gdiscT〚i〛 = Anum (gdisc〚i〛 + gdiscl〚i〛), {i, 1, Anum}]

In[•]:= pT = ListPlot[gdiscT, PlotStyle → clist〚State〛];
```

##### Describe normalized dispersion of areole conductances around mean for upper surface

```
In[•]:= sqergsu = Table[0, Anum];

In[•]:= Do[sqergsu〚i〛 = (Anum gdisc〚i〛 - gsu)^2, {i, 1, Anum}]

In[•]:= RMSEU = Sqrt[Total[sqergsu] / Anum];

In[•]:= NRMSEU = RMSEU / gsu;
```

#### Calculations of areole by areole

As vcmax is scaled to whole leaf, need to solve each areole as if it were a whole leaf: gs is re-normalized to whole leaf by Anum, and when totaling Ak to find gas exchange observed value (whole leaf) divide total by Anum.

Declare variables

*In[•]:=*

```
Ak = Table[Symbol["A" <> ToString[i]], {i, Anum}];
```

*In[•]:=*

```
Avk = Table[0, Length[Anum]];
```

*In[•]:=*

```
solk = Table[0, Anum];
ciUk = Table[0, Anum];
ciLk = Table[0, Anum];
AUk = Table[0, Anum];
ALk = Table[0, Anum];
At = Table[Atot, Length[Ak]];
Aktot = Table[0, Anum];
lowA = Table[0, Anum];
highA = Table[0, Anum];
avgc = Table[0, Anum];
cck = Table[0, Anum];
fc = Table[0, Anum];
sol = Table[0, Length[calist]]
```

*Out[•]=*

```
{0, 0, 0, 0, 0, 0, 0, 0, 0}
```

Create a table of areole solutions to be solved for individual Aks and cl given stomatal distributions and cu.

*In[•]:=*

```
Do[fc〚i〛 = c[Anum gdisc〚i〛, Anum gdiscl〚i〛, Ak〚i〛], {i, 1, Anum}]
(* At this point Ak is a list of variables A1,A2...A100 *)
```

*In[•]:=*

```
fc;
```

Find expressions (using true conductances) for avg ci and cc,k to feed into Farquhar model to find areole specific A (Ak)

*In[•]:=*

$$\text{avgc} = \frac{1}{L} \int_0^L \text{fc} \, dz;$$

*In[•]:=*

```
cck = avgc - Ak / gm;
```

#### Find expressions for fluxes of CO2 from each areole as functions of Ak and cl

In[•]:= $\text{lowA} = -\dfrac{\phi\ \text{cD}}{1.6\ \tau}\ \partial_z\ \text{fc}\ /.\ \ z \to L;$

In[•]:= $\text{highA} = -\dfrac{\phi\ \text{cD}}{1.6\ \tau}\ \partial_z\ \text{fc}\ /.\ \ z \to 0;$

#### Find expressions for Farquhar model A for each areole Avk from avg ci expressions as functions of Ak and cl and start equation list with constraint all lower fluxes sum to zero

```
In[•]:= Avk = Av /. cc → cck;

In[•]:= EQlist = Table[0, Anum + 1];

In[•]:= EQlist⟦1⟧ = cl == cu;

In[•]:= EQlist;
```

#### Add equalities between Farquhar model total assimilation per areole ‘Avk’ and total flux across upper and lower surfaces ‘highA-lowA’ (note sign convention: lower out is positive)

```
In[•]:= Do[ EQlist⟦i + 1⟧ = Avk⟦i⟧ == highA⟦i⟧ - lowA⟦i⟧, {i, 1, Anum}]
        seeds = Table[0, Anum + 1];

In[•]:= seeds⟦1⟧ = Transpose[{cl, cu}];

In[•]:= Aseed = Transpose[{Ak, At}];

In[•]:= Do[seeds⟦i + 1⟧ = Aseed⟦i⟧, {i, 1, Anum}];
```

#### Find solution to system for areole specific Ak and cu.<br>Loop through all ca values for A/ci curve, setting cu to ca and then solving system and building table of solutions for each ca.

```
In[•]:= seeds;

In[•]:= Do[ca = calist⟦j⟧;
         EQlistcu = EQlist /. cu → calist⟦j⟧;
         seedscu = seeds /. cu → calist⟦j⟧;
         sol⟦j⟧ = FindRoot[EQlistcu, seedscu,  MaxIterations → 200], {j, 1, Length[calist]}]
```

##### Pull out particular solutions at ca=400 ‘calist[[8]]’ for all areole assimilation rates ‘Ak’ and and all areole ci gradients ‘fc.’

```
In[•]:= Aksol = Ak /. sol〚8〛 /. cu → calist〚8〛;

In[•]:= fcsol = fc /. sol〚8〛 /. cu → calist〚8〛;
```

##### Find upper and lower ci cl

```
In[•]:= ciUk = fcsol /. z → 0 /. cu → calist〚8〛;

In[•]:= ciLk = fcsol /. z → L /. cu → calist〚8〛;

In[•]:= clow = cl /. sol〚8〛 /. cu → calist〚8〛;

In[•]:= dcik = (ciUk - ciLk); (* dci for each areole *)
```

##### Find areole scale fluxes (pos is inward: sum for each leaf surface and add for total A) from cu=400 sol

```
In[•]:= Do[AUk〚i〛 = gdisc〚i〛/1.6 (cu - ciUk〚i〛), {i, 1, Anum}]

In[•]:= Do[ALk〚i〛 = gdiscl〚i〛/1.6 (clow - ciLk〚i〛), {i, 1, Anum}]

In[•]:= Do[Aktot〚i〛 = AUk〚i〛 + ALk〚i〛 /. cu → calist〚8〛, {i, 1, Anum}]
```

#### Check solution conserves CO2

##### Find average ci and cc in each individual areole

```
In[•]:= cikM = avgc /. sol〚8〛 /. cu → calist〚8〛;
        cckM = cikM - Aksol / gm;
```

##### Find A for each areole based on avg cc and Av Farquhar model (should match Ak as used avg cc to drive areole model)

```
In[•]:= AvkMcc = 10^6 Av /. cc → cckM /. cu → calist〚8〛; (* areole scale Farquhar model *)
```

##### Find totals at leaf level for different representations of total A

```
In[•]:= 10^6 Total[Aksol] / Anum (* Areole  solutions for Ak *)

Out[•]=
        19.8242
```

In[•]:=

```
10^6 Total[Aktot] (* Sum upper and lower CO2 fluxes for each areole *)
```

Out[•]=

```
19.8242
```

In[•]:=

```
Total[AvkMcc] / Anum
 (* Areole scale Farquahr model mean, should be exactly Aktot *)
```

Out[•]=

```
19.8242
```

In[•]:=

```
10^6 Av /. cc → Total[cckM] / Anum
   (* Farquhar model inverted at leaf scale based on average areole mean ci *)
```

Out[•]=

```
20.4297
```

#### Check upper and lower individual areole fluxes of CO2:

In[•]:=

```
AUksol = Table[0, Anum];
ALksol = Table[0, Anum];
Do[AUksol⟦i⟧ = gdisc⟦i⟧/1.6 (cu - ciUk⟦i⟧) /. cu → calist⟦8⟧, {i, 1, Anum}];
Do[ALksol⟦i⟧ = gdiscl⟦i⟧/1.6 (clow - ciLk⟦i⟧), {i, 1, Anum}];
AUksol 10^6 Anum;
ALksol 10^6 Anum;
(AUksol + ALksol) 10^6 Anum;
Total[ALksol] (* Expected value zero *)
```

Out[•]=

```
0.
```

#### Energy balance at areole scale: simple balance of dominant terms: absorbed radiation, sensible and latent heat: RN=H+$\lambda$E. As the areole heats up, driving force increases but so does H, leading to inhomogenous Ek. NOe that calculations are done at normalized to leaf area scale (per msq) so gs is Anum*gdisc.

In[•]:=

```
ETk = Table[0, Anum];
```

In[•]:=

```
dXk = Table[0, Anum];
VPDk = Table[0, Anum];
Tk = Table[0, Anum];
RNk = Table[RN, Anum]; (* solving energy balance on leaf area basis *)
```

In[•]:=

```
H = Table[0, Anum];
```

```
In[•]:= Do[Tk〚i〛 = Tl /. FindRoot[
     RNk〚i〛 == (λ (1 / (Anum gdisc〚i〛) + δ / cD) ^ -1) (χ[1, Tl] - χa) + 2 kvh / δ (Tl - Ta),
     {Tl, Ta}, MaxIterations → 200], {i, 1, Anum}]
```

```
In[•]:= Tk - 273.15
Out[•]=
{30.6815, 30.5914, 30.5505, 30.5218, 30.4993, 30.4804, 30.464, 30.4494, 30.4362,
 30.424, 30.4126, 30.4019, 30.3918, 30.3821, 30.3729, 30.3639, 30.3553,
 30.3469, 30.3387, 30.3307, 30.3229, 30.3152, 30.3075, 30.3, 30.2925, 30.285,
 30.2776, 30.2701, 30.2627, 30.2552, 30.2477, 30.24, 30.2323, 30.2244, 30.2164,
 30.2082, 30.1997, 30.191, 30.182, 30.1725, 30.1625, 30.1519, 30.1406, 30.1283,
 30.1146, 30.0992, 30.0811, 30.0585, 30.0272, 29.9521, 28.7493, 28.5776,
 28.5063, 28.4585, 28.4218, 28.3919, 28.3663, 28.3439, 28.3239, 28.3056,
 28.2888, 28.2732, 28.2586, 28.2448, 28.2317, 28.2191, 28.2071, 28.1955,
 28.1843, 28.1734, 28.1628, 28.1525, 28.1423, 28.1324, 28.1225, 28.1128,
 28.1032, 28.0937, 28.0842, 28.0747, 28.0652, 28.0557, 28.0461, 28.0364,
 28.0266, 28.0166, 28.0065, 27.996, 27.9853, 27.9742, 27.9626, 27.9503,
 27.9374, 27.9234, 27.9082, 27.8911, 27.8714, 27.8473, 27.8146, 27.748}
```

```
In[•]:= Ta - 273.15
Out[•]=
28.31
```

```
In[•]:= Do[dXk〚i〛 = (χ[1, Tk〚i〛] - χa), {i, 1, Anum}];
```

```
In[•]:= dXk
Out[•]=
{0.0151055, 0.0148806, 0.0147786, 0.0147075, 0.0146515, 0.0146048, 0.0145643,
 0.0145281, 0.0144954, 0.0144652, 0.0144371, 0.0144107, 0.0143858, 0.014362,
 0.0143392, 0.0143172, 0.0142959, 0.0142753, 0.0142552, 0.0142355, 0.0142162,
 0.0141972, 0.0141784, 0.0141599, 0.0141415, 0.0141232, 0.014105, 0.0140867,
 0.0140685, 0.0140501, 0.0140317, 0.014013, 0.0139941, 0.0139748, 0.0139552,
 0.0139352, 0.0139145, 0.0138932, 0.0138711, 0.013848, 0.0138237, 0.0137979,
 0.0137703, 0.0137403, 0.0137072, 0.0136696, 0.0136256, 0.013571, 0.013495,
 0.0133136, 0.0105008, 0.010113, 0.00995324, 0.00984623, 0.00976451, 0.00969776,
 0.00964092, 0.00959114, 0.00954663, 0.0095062, 0.00946902, 0.00943448, 0.00940212,
 0.0093716, 0.00934262, 0.00931496, 0.00928844, 0.0092629, 0.0092382, 0.00921424,
 0.00919092, 0.00916814, 0.00914583, 0.00912393, 0.00910236, 0.00908106,
 0.00905997, 0.00903905, 0.00901823, 0.00899746, 0.00897668, 0.00895584,
 0.00893488, 0.00891372, 0.00889231, 0.00887054, 0.00884834, 0.0088256,
 0.00880218, 0.00877793, 0.00875264, 0.00872607, 0.00869786, 0.00866754,
 0.00863442, 0.00859741, 0.00855466, 0.00850252, 0.00843178, 0.00828823}
```

```
In[•]:= Do[ETk〚i〛 = dXk〚i〛 ((1 / (Anum gdisc〚i〛) + δ / cD) ^ -1), {i, 1, Anum}]
```

*In[•]:=* **ETk;**

*In[•]:=* **λE = λ ETk;**

*In[•]:=* **Do[H⟦i⟧ = 2 kvh / δ (Tk⟦i⟧ – Ta), {i, 1, Anum}]**

*In[•]:=* **H;**

*In[•]:=* **Do[VPDk⟦i⟧ = dXk⟦i⟧ Patm 10^–3, {i, 1, Anum}]**

*In[•]:=*
$$dXM = (1 / Anum) \sum_{i=1}^{Anum} dXk[\![i]\!]$$

*Out[•]=*

0.0116444

*In[•]:=*
$$VPDM = (1 / Anum) \sum_{i=1}^{Anum} VPDk[\![i]\!]$$

*Out[•]=*

1.17958

*In[•]:=*
$$ETM = (1 / Anum) \sum_{i=1}^{Anum} ETk[\![i]\!]$$

*Out[•]=*

0.00386731

*In[•]:=*
$$gsET = \left(\frac{dXM}{ETM} - \frac{\delta}{cD}\right) \text{\textasciicircum} -1$$

*Out[•]=*

0.398249

*In[•]:=* **gsu – gsET**

*Out[•]=*

0.201861

#### Check that calculation of gs from E and dX at areole level unbiased

*In[•]:=* **gsETk = Table[0, Anum];**

*In[•]:=*
$$Do\left[gsETk[\![i]\!] = \left(\frac{dXk[\![i]\!]}{ETk[\![i]\!]} - \frac{\delta}{cD}\right) \text{\textasciicircum} -1, \{i, 1, Anum\}\right]$$

*In[•]:=* **gsETk;**

*In[•]:=*
$$gsETkM = (1 / Anum) \sum_{i=1}^{Anum} gsETk[\![i]\!]$$

*Out[•]=*

0.600111

*In[•]:=*

```
gsETkMErr = (gsETkM - gsu) / gsu
```

*Out[•]=*

```
0.
```

##### EB plots of VPD and Temperature across areoles

*In[•]:=*

```
pvpd = ListPlot[VPDk, PlotStyle → clist〚State〛]
```

*Out[•]=*

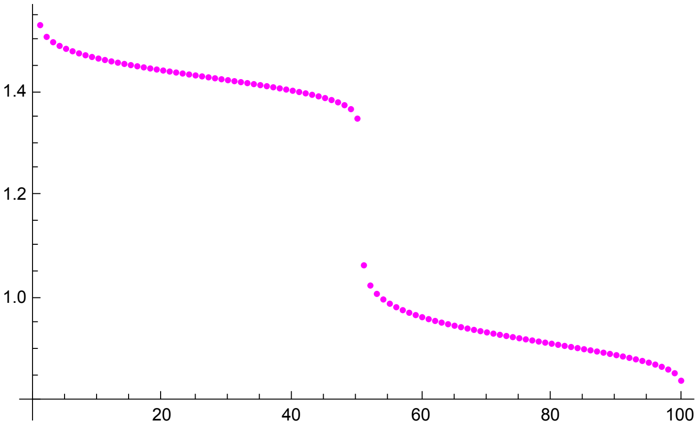


*In[•]:=*

```
pTk = ListPlot[Tk - 273.15, PlotStyle → clist〚State〛]
```

*Out[•]=*

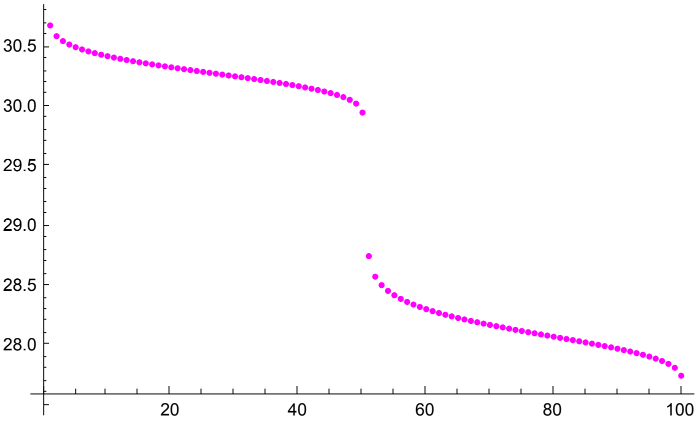


#### Find Ohmic Equivalent terms as observed by gas exchange (assuming here than ct, ctk=0 so all fluxes over upper surface only.)

*In[•]:=*

```
AkGT = Total[Aktot];
(* Gas ex measures total CO2 flux into leaf: for some experiments lower
   is net zero aso thia represents total CO2 into upper surface *)
```

##### Ohmic model ci,u based on observed upper surface gx (AkGT, gsET)

```
In[•]:= Ocui = cu - 1.6 AkGT / gsET /. cu → calist〚8〛
Out[•]=
        0.000320354
```

#### Areole (true) ci measures and aggregates (mean across areoles ))

```
In[•]:= ciukM = Total[ciUk] / Anum;

In[•]:= cilkM = Total[ciLk] / Anum;

In[•]:= McckM = Total[cckM] / Anum ;(* mean of cc's across areoles *)

In[•]:= McikM = Total[cikM] / Anum; (* mean of average ci's across areoles *)

In[•]:= dcikM = Total[dcik] / Anum; (* average dci across all areoles *)

In[•]:= Mgmk = AkGT / (McikM - McckM)
Out[•]=
        0.2

In[•]:= Mgiasck = AkGT / (3 (ciukM - McikM))
Out[•]=
        1.57031

In[•]:= MgmkErr = (gm - Mgmk) / gm;
        MgiasckErr = (giasc - Mgiasck) / giasc;
```

##### Inverse modeling of Ohmic avg ci, ciu, cc from true FM fed A averaged across leaf surface and true gm, giasc compared to areole mean quantities:<br>Expected to hold for all sims (Check) as products of areole specific properties with constants (gm, giasc) should be well-behaved.

```
In[•]:= MccAv = cc /. FindRoot[AkGT == Av, {cc, McckM}]
Out[•]=
        0.000163576

In[•]:= MciAv = MccAv + AkGT / gm
Out[•]=
        0.000262698

In[•]:= MciAVErr = 100 (McikM - MciAv) / McikM
Out[•]=
        1.77361
```

```
In[•]:= MciuAv = MciAv + AkGT / (3 giasc)
Out[•]=
        0.000266906

In[•]:= MciuAvErr = 100 (ciukM – MciuAv) / ciukM
Out[•]=
        1.74614
```

##### Ohmic gm inference based on current observed gias,c AkGT and inverted FM to get Ohmic cc (MccAv)

```
In[•]:= Ogm = AkGT / (Ocui – MccAv)
Out[•]=
        0.126448
```

##### Ohmic errors relative to true areole means: This comparison is valid if areole means behave well above

```
In[•]:= ciUErr = 100 (ciukM – Ocui) / ciukM
           (* Percent error of upper ci calculated gas ex vs true areole mean value *)
Out[•]=
        –17.9295

In[•]:= gsuErr = 100 (gsu – (1.6 AkGT / (cu – MciuAv))) / gsu /.
          cu → calist〚8〛 (* Percent error in GX Ob gsET relative to corrected
            value that gives Fm expected value of ci in OHmic calculation. *)
Out[•]=
        60.2876

In[•]:= gsErr = 100 (gsET – gsu) / gsu (* Error in apparent gsET vs true gsu *)
Out[•]=
        –33.6373

In[•]:= OgmErr = 100 (gm – Ogm) / gm
Out[•]=
        36.7761
```

#### Plot A/ci results

```
In[•]:= fmcc = 10^–6 Table[10 i, {i, 1, 40}];

In[•]:= fmA = Av /. cc → fmcc;

In[•]:= fmAcc = Transpose[{fmcc, fmA}];
        fmAccP = ListPlot[fmAcc, PlotStyle → Black, Joined → True];
        (* True Farquhar model A/ci relation at areole scale *)
```

```
In[•]:= OcuiP = ListPlot[{{Ocui, AkGT}}, PlotStyle → Blue]; (* gas x cui *)

In[•]:= McckMP = ListPlot[{{McckM, AkGT}}, PlotStyle → Green];
        (* Measured A vs actual mean areole average ci*)

In[•]:= MccAvP = ListPlot[{{MccAv, AkGT}}, PlotStyle → Black];
        (* Measured A vs FM Av inverse cc*)

In[•]:= Show[McckMP, MccAvP] (*Black dot should cover green dot*)
```

*Out[•]=*

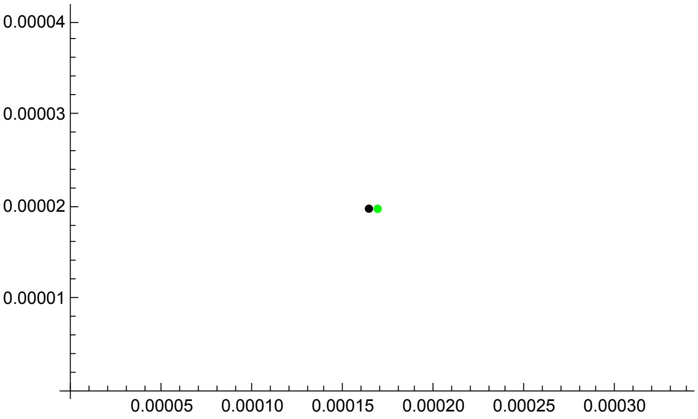


```
In[•]:= Show[fmAccP, OcuiP, MccAvP] (* Black is Fm cc, Blue dot is GX value ciu *)
```

*Out[•]=*

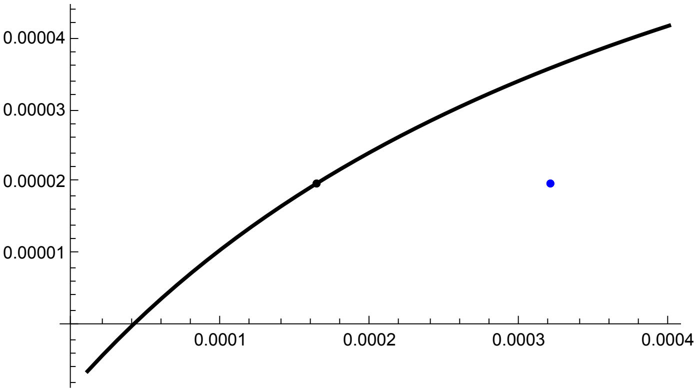


##### Scaled A/ci curves at areole scale: ‘acik’ is areole avg ci and A from solution so should follow FM; aciUk is ciU vs sum of upper and lower fluxes (should be equal to Aksol).

```
In[•]:= Acik = Transpose[{10^6 cikM, 10^6 Aksol}];
        AciUk = Transpose[{10^6 ciUk, 10^6 Anum Aktot}];
        AUciUk = Transpose[{10^6 ciUk, 10^6 Anum AUksol}];

In[•]:= AcikP = ListPlot[Acik, PlotStyle → {Red, Thick}];

In[•]:= AciUkP = ListPlot[AciUk, PlotStyle → {Blue, Thick}];
```

*In[•]:=*

```
AUciUkP = ListPlot[AUciUk, PlotStyle → {Magenta, Thick}];
```

*In[•]:=*

```
scfmAci = Transpose[{10^6 fmcc, 10^6 fmA}];
scfmAciP = ListPlot[scfmAci, PlotStyle → {Black, Thick}, Joined → True];
(* True Farquhar model A/ci relation at areole scale *)
```

*In[•]:=*

```
scOcuiP = ListPlot[{{10^6 Ocui, 10^6 AkGT}},
   PlotStyle → Blue, PlotMarkers → "OpenMarkers"]; (* gas x cui *)
```

*In[•]:=*

```
Show[scfmAciP, AUciUkP, AciUkP, AcikP, scOcuiP, PlotRange → All, AxesOrigin → {0, 0},
 AxesStyle → Directive[Black, 28], ImageSize → 600, AspectRatio → 1]
```

*Out[•]=*

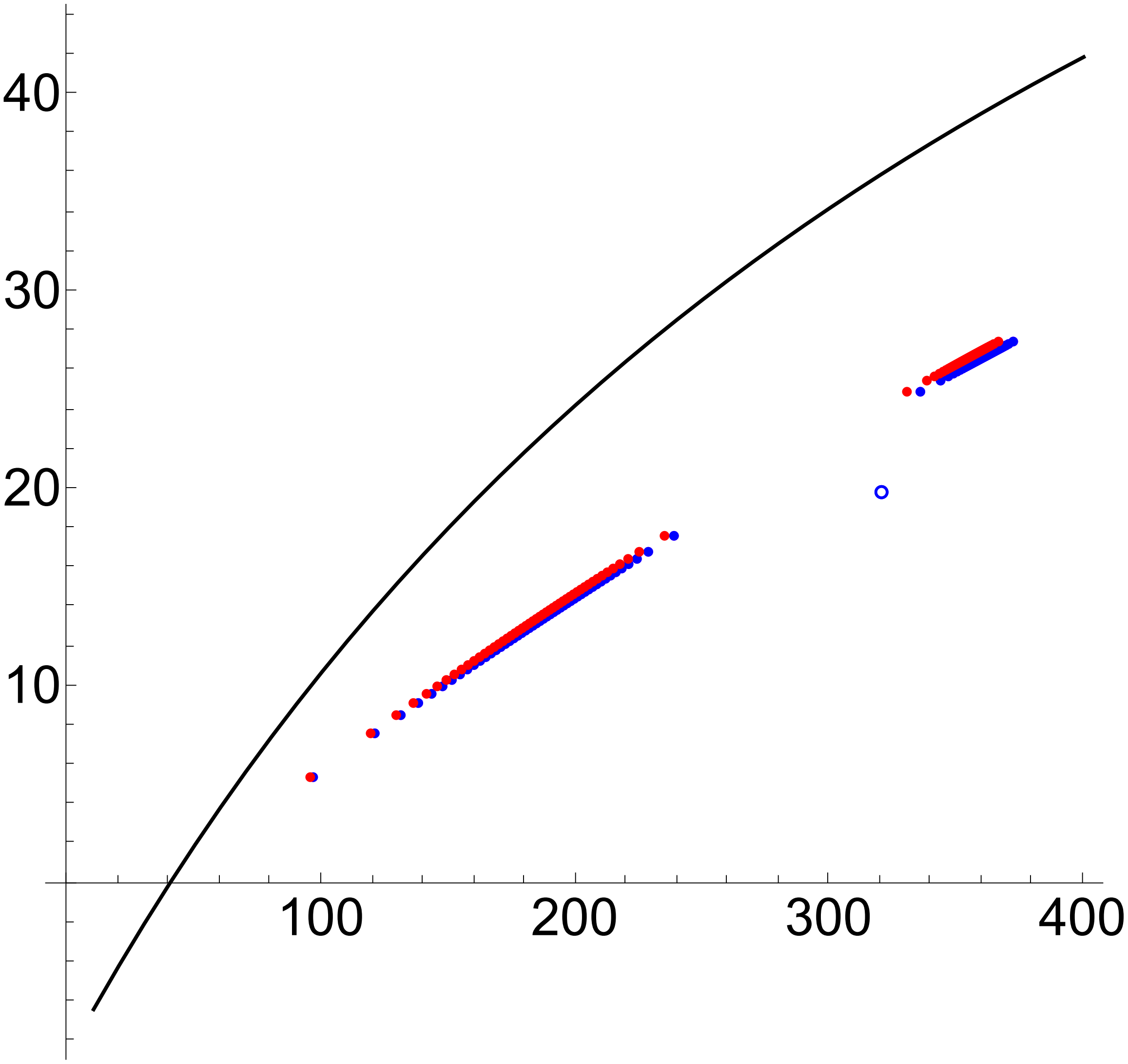


#### Build A Ociu curve from all solutions

*In[•]:=*

```
sol〚1〛;
```

```
In[•]:= AllOcui = Table[0, Length[calist]];

        AllAkGT = Table[0, Length[calist]];

In[•]:= Do[ca = calist〚j〛;
          Aksol = Ak /. sol〚j〛 /. cu → calist〚j〛;
          fcsol = fc /. sol〚j〛 /. cu → calist〚j〛;
          ciUk = fcsol /. z → 0 /. cu → calist〚j〛;
          ciLk = fcsol /. z → L /. cu → calist〚j〛;
          clow = cl /. sol〚j〛 /. cu → calist〚j〛;
          AkGT = Total[Aksol] / Anum;
          Ocui = cu - 1.6 AkGT / (gsET) (* Ohmic upper ci*) /. cu → calist〚j〛;
          AllOcui〚j〛 = Ocui;
          AllAkGT〚j〛 = AkGT;
          OAciu = Transpose[{AllOcui, AllAkGT}], {j, 1, Length[calist]}];

In[•]:=
        OAciuP = ListPlot[OAciu, PlotStyle → Blue, Joined → True];
        (* State 1 ref curve gasx cui *)
```

Black line is Farquhar model and areole scale true relation, Red is gas ex A/ci based on Ohmic ci_avg using Ogiasc, Blue is Ohmic A/ciu.

```
In[•]:= Show[OAciuP, fmAccP, PlotRange → All]
Out[•]=
```

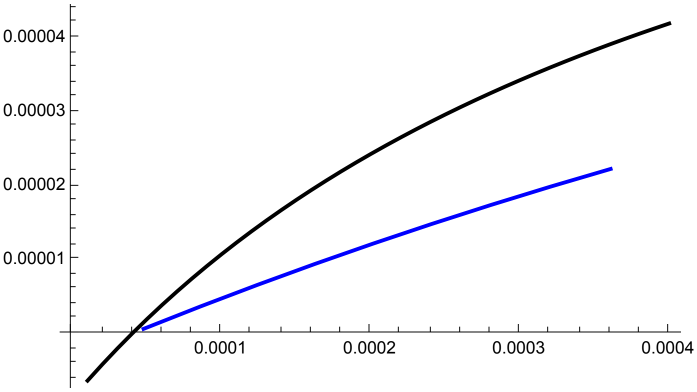


```
In[•]:= Egs = gsu;

In[•]:=
```

#### Accumulate Plots: avgciAciP and ciAciP are state 1 ref curves

*In[•]:=*

```
ToExpression["OAciuP" <> ToString[Evaluate[State]] <> " = OAciuP "];
(* Aciu curve from state of choice BLUE *)
ToExpression["fmAccP" <> ToString[Evaluate[State]] <> " = fmAccP "];
(* Aci curve Farquhar model for kth areole ci, BLACK *)
ToExpression["OcuiP" <> ToString[Evaluate[State]] <> " = OcuiP "];
(*Point data: A vs  Ohmic (gas ex) upper  ci, BLUE *)
ToExpression["McckMP" <> ToString[Evaluate[State]] <> " = McckMP "];
(*Point data: A vs true mean areole avg ci, GREEN *)
ToExpression["MccAvP" <> ToString[Evaluate[State]] <> " = MccAvP "];
(*Point data: A vs FM Av inverse ci, BLACK *)
ToExpression["p" <> ToString[Evaluate[State]] <> " = p "];
(* Upper pdf distribution gs *)
ToExpression["pd" <> ToString[Evaluate[State]] <> " = pd "];
(* Lower pdf distribution gs *)
ToExpression["pu" <> ToString[Evaluate[State]] <> " = pu "];
(* Upper areole distribution gs *)
ToExpression["pl" <> ToString[Evaluate[State]] <> " = pl "];
(* Lower areole distribution gs *)
ToExpression["pT" <> ToString[Evaluate[State]] <> " = pT "];
ToExpression["pvpd" <> ToString[Evaluate[State]] <> " = pvpd "];
ToExpression["pTk" <> ToString[Evaluate[State]] <> " = pTk "];
```

##### Accumulate Data

*In[•]:=*

```
ToExpression["gmd" <> ToString[Evaluate[State]] <> " = gmd "];
ToExpression["ɤtd" <> ToString[Evaluate[State]] <> " = ɤtd "];
ToExpression["AkGT" <> ToString[Evaluate[State]] <> " = AkGT "];
ToExpression["Egs" <> ToString[Evaluate[State]] <> " = Egs "];
ToExpression["gsET" <> ToString[Evaluate[State]] <> " = gsET "];
ToExpression["VPDM" <> ToString[Evaluate[State]] <> " = VPDM "];
ToExpression["LFA" <> ToString[Evaluate[State]] <> " = LFA "];
ToExpression["LFAErr" <> ToString[Evaluate[State]] <> " = LFAErr "];
ToExpression["ciUErr" <> ToString[Evaluate[State]] <> " = ciUErr "];
ToExpression["gsuErr" <> ToString[Evaluate[State]] <> " = gsuErr "];
ToExpression["NRMSEU" <> ToString[Evaluate[State]] <> " = NRMSEU "];
ToExpression["RMSEU" <> ToString[Evaluate[State]] <> " = RMSEU "];
ToExpression["OgmErr" <> ToString[Evaluate[State]] <> " = OgmErr "];
ToExpression["MgmkErr" <> ToString[Evaluate[State]] <> " = MgmkErr "];
ToExpression["MgiasckErr" <> ToString[Evaluate[State]] <> " = MgiasckErr"];
ToExpression["gsuErr" <> ToString[Evaluate[State]] <> " = gsuErr"];
ToExpression["gsErr" <> ToString[Evaluate[State]] <> " = gsErr"];
```

### Results

*In[•]:=*

```
AkGTt = {AkGT1, AkGT2, AkGT3, AkGT4, AkGT5, AkGT6}
 (* Total of all areole k photosynthesis from FM(mean ci of kth areole)*)
```

*Out[•]=*

```
{0.0000274432, 0.0000272958, 0.0000268138,
 0.0000262029, 0.0000250078, 0.0000222181}
```

*In[•]:=*

```
gsETt = {gsET1, gsET2, gsET3, gsET4, gsET5, gsET6}
 (* gs form  for E/dXM in upper cuvette, used to predict ciu from A, cu *)
```

*Out[•]=*

```
{0.581984, 0.573882, 0.550771, 0.517972, 0.466365, 0.398249}
```

*In[•]:=*

```
ciUErrt = {ciUErr1, ciUErr2, ciUErr3, ciUErr4, ciUErr5, ciUErr6}
 (* Percent error of Ohmic upper ci versus true areole avg,
 (true-apparent)/true *)
```

*Out[•]=*

```
{-0.597456, -0.959055, -2.22683, -3.74338, -7.13534, -17.9295}
```

```
gsErrt = {gsErr1, gsErr2, gsErr3, gsErr4, gsErr5, gsErr6}
 (* Percent error in gs GX vs true GSU, (true-apparent)/true.*)
```

*Out[•]=*

```
{-3.00389, -4.37276, -8.39203, -13.7301, -22.2713, -33.6373}
```

*In[•]:=*

```
gsuErrt = {gsuErr1, gsuErr2, gsuErr3, gsuErr4, gsuErr5, gsuErr6}
 (* Percent error in gsu if corrected to value expected from MciAv and AkGT,
 (true gsu-apparent)/true gsu.*)
```

*Out[•]=*

```
{5.99579, 8.98623, 17.7859, 26.8476, 40.5073, 60.2876}
```

*In[•]:=*

```
NRMSEUT = {NRMSEU1, NRMSEU2, NRMSEU3, NRMSEU4, NRMSEU5, NRMSEU6}
```

*Out[•]=*

```
{0.249599, 0.299723, 0.413324, 0.542222, 0.709298, 0.866325}
```

*In[•]:=*

```
RMSEUT = {RMSEU1, RMSEU2, RMSEU3, RMSEU4, RMSEU5, RMSEU6}
```

*Out[•]=*

```
{0.149761, 0.179871, 0.248501, 0.325555, 0.425572, 0.519891}
```

*In[•]:=*

```
OgmErrt = {OgmErr1, OgmErr2, OgmErr3, OgmErr4, OgmErr5, OgmErr6}
```

*Out[•]=*

```
{5.65632, 6.60484, 9.81573, 13.2875, 20.1774, 36.7761}
```

*In[•]:=*

```
MgmkErrt = {MgmkErr1, MgmkErr2, MgmkErr3, MgmkErr4, MgmkErr5, MgmkErr6}
```

*Out[•]=*

$\{0., -1.38778 \times 10^{-16}, -1.38778 \times 10^{-16},$
$-2.77556 \times 10^{-16}, -6.93889 \times 10^{-16}, -8.32667 \times 10^{-16}\}$

*In[•]:=*

```
MgiasckErrt =
 {MgiasckErr1, MgiasckErr2, MgiasckErr3, MgiasckErr4, MgiasckErr5, MgiasckErr6}
```

*Out[•]=*

$\{6.50447 \times 10^{-15}, 1.41402 \times 10^{-15}, -1.7251 \times 10^{-14},$
$-4.66625 \times 10^{-15}, -6.22167 \times 10^{-15}, -8.34269 \times 10^{-15}\}$

*In[•]:=*

```
VPDMt = {VPDM1, VPDM2, VPDM3, VPDM4, VPDM5, VPDM6}
```

*Out[•]=*

```
{1.07996, 1.08369, 1.09467, 1.11088, 1.13844, 1.17958}
```

### Distributions

*In[•]:=*

```
Show[p1, p2, p3, p4, p5, p6, PlotRange → All,
 AxesStyle → Directive[Black, 28], PlotStyle → {Thick}, AspectRatio → 1]
```

*Out[•]=*

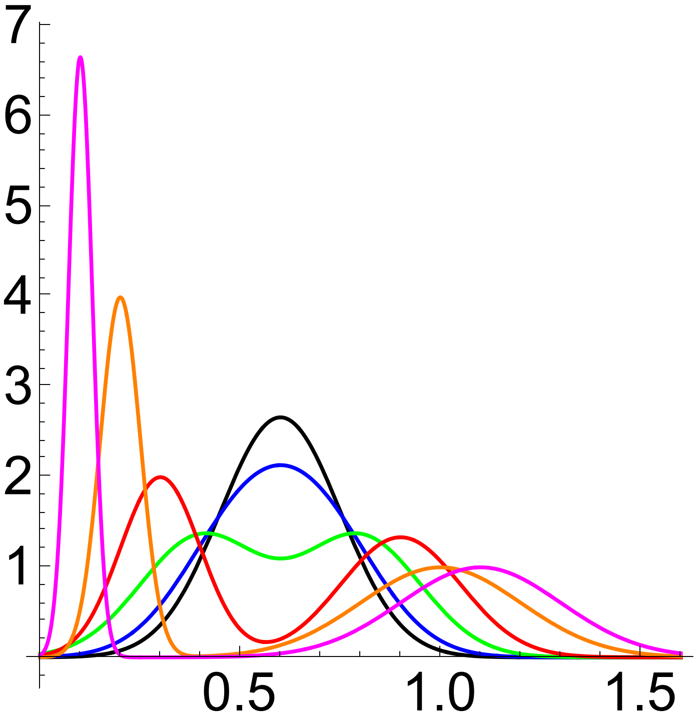

*In[•]:=*

```
Show[pu1, pu2, pu3, pu4, pu5, pu6, AxesStyle → Directive[Black, 28], PlotRange → All]
Show[pl6, pl2, pl3, pl4, pl5, pl1, AxesStyle → Directive[Black, 18], PlotRange → All]
Show[pT1, pT2, pT3, pT4, pT5, pT6, AxesStyle → Directive[Black, 18],
 PlotRange → {{0, 100}, {0, 2}}, AxesOrigin → {0, 0}]
```

*Out[•]=*

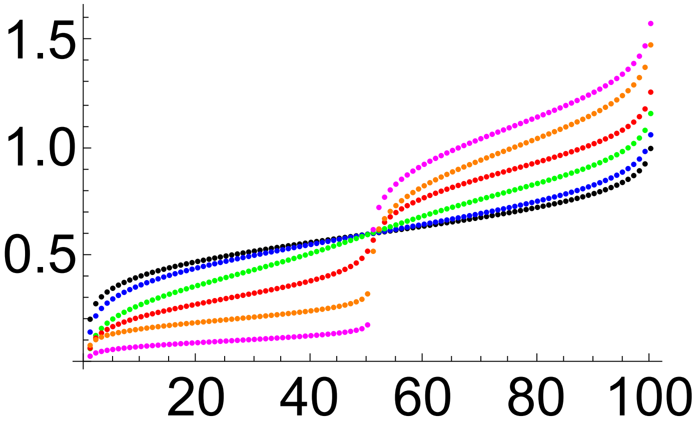


*Out[•]=*

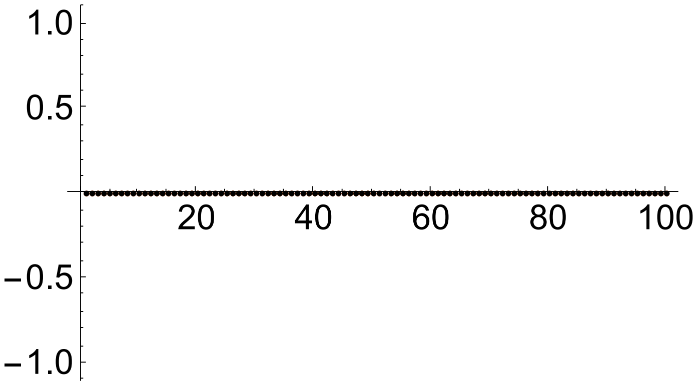


*Out[•]=*

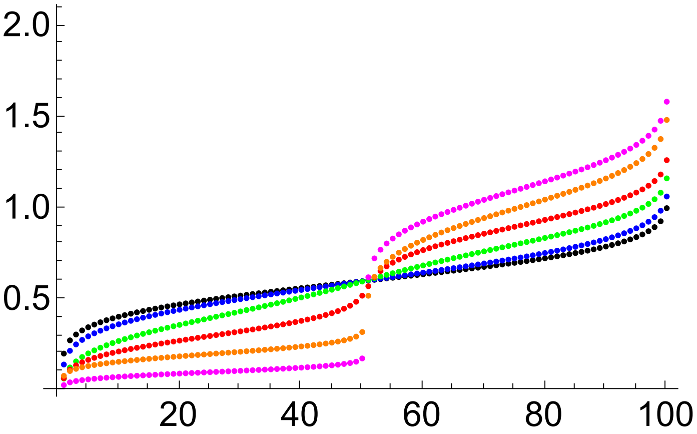

*In[•]:=*

```
Show[pvpd6, pvpd2, pvpd3, pvpd4, pvpd5, pvpd1,
 AxesStyle → Directive[Black, 18], PlotRange → All]
```

*Out[•]=*

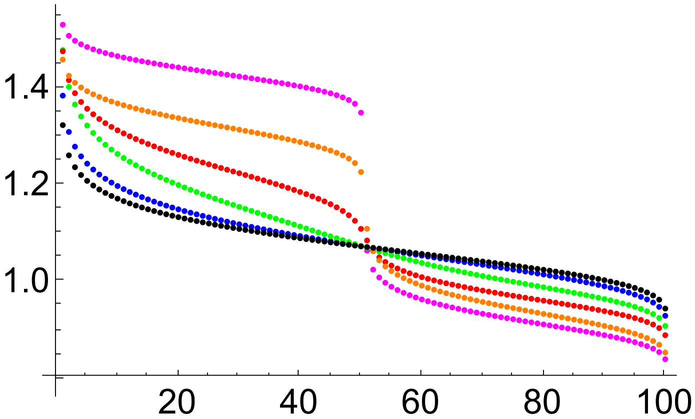


*In[•]:=*

```
Show[pTk6, pTk2, pTk3, pTk4, pTk5, pTk1,
 AxesStyle → Directive[Black, 18], PlotRange → All]
```

*Out[•]=*

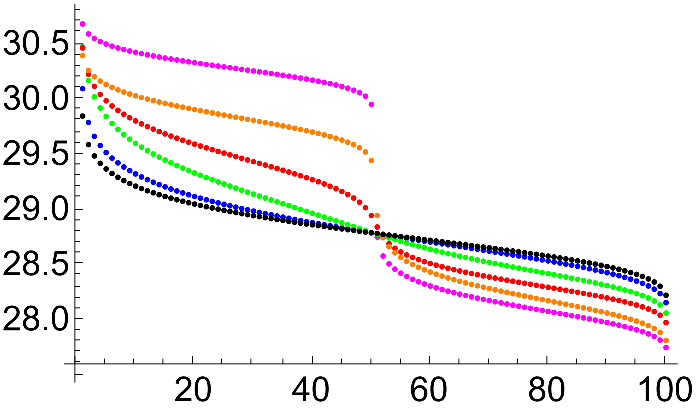

#### A/ci plots

*In[•]:=*

```
Show[fmAccP1, OAciuP1, OcuiP1, OcuiP2, OcuiP3, OcuiP4, OcuiP5,
 OcuiP6, PlotRange → {{.00032, .00035}, {.000019, .0000265}},
 AxesOrigin → {.00032, .000019}, AxesStyle → Directive[Black, 28],
 PlotStyle → {Black, Thick}, ImageSize → 800, AspectRatio → 2 / 3]
```

*Out[•]=*

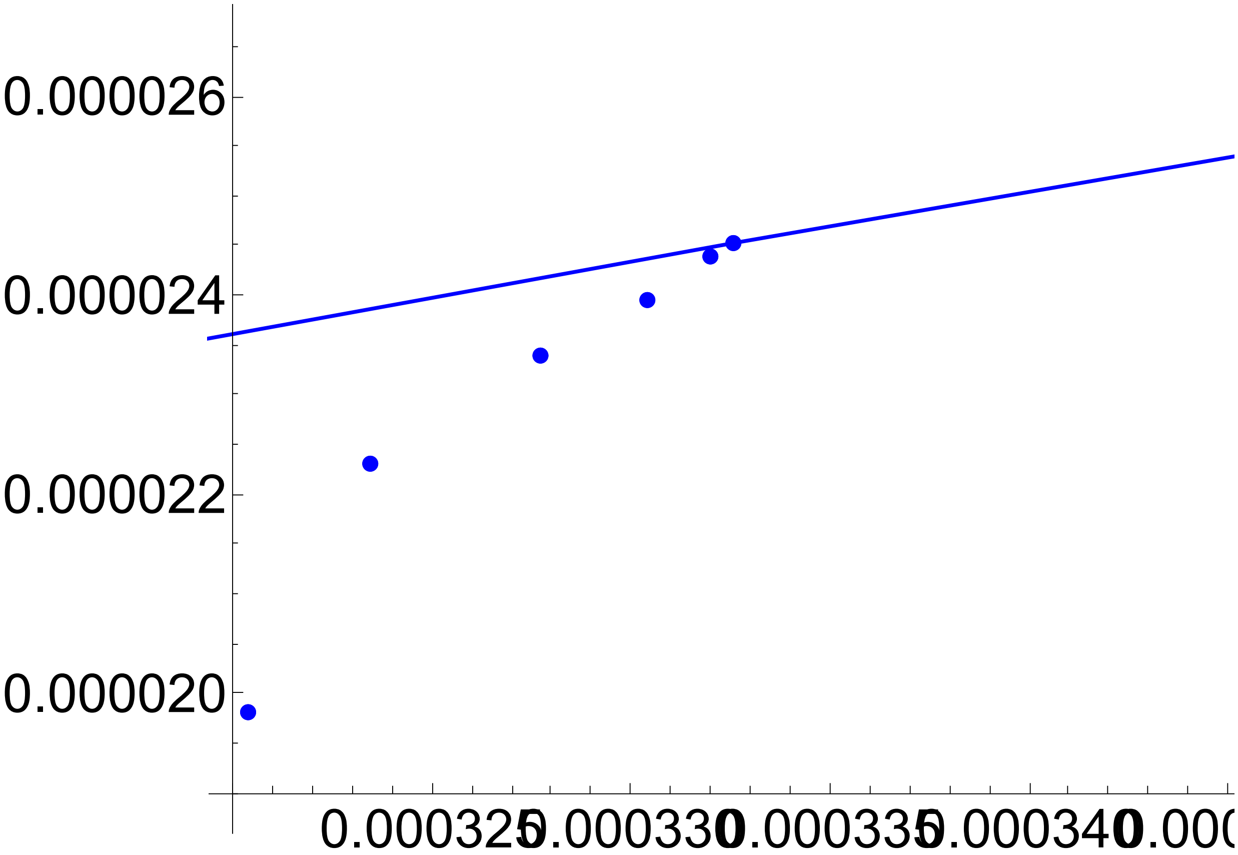

*In[•]:=*

```
Show[scfmAciP, AUciUkP, AciUkP, AcikP, scOcuiP,
 PlotRange → {{210, 350}, {0, 40}}, AxesOrigin → {210, 0},
 AxesStyle → Directive[Black, 28], ImageSize → 600, AspectRatio → 1]
```

*Out[•]=*

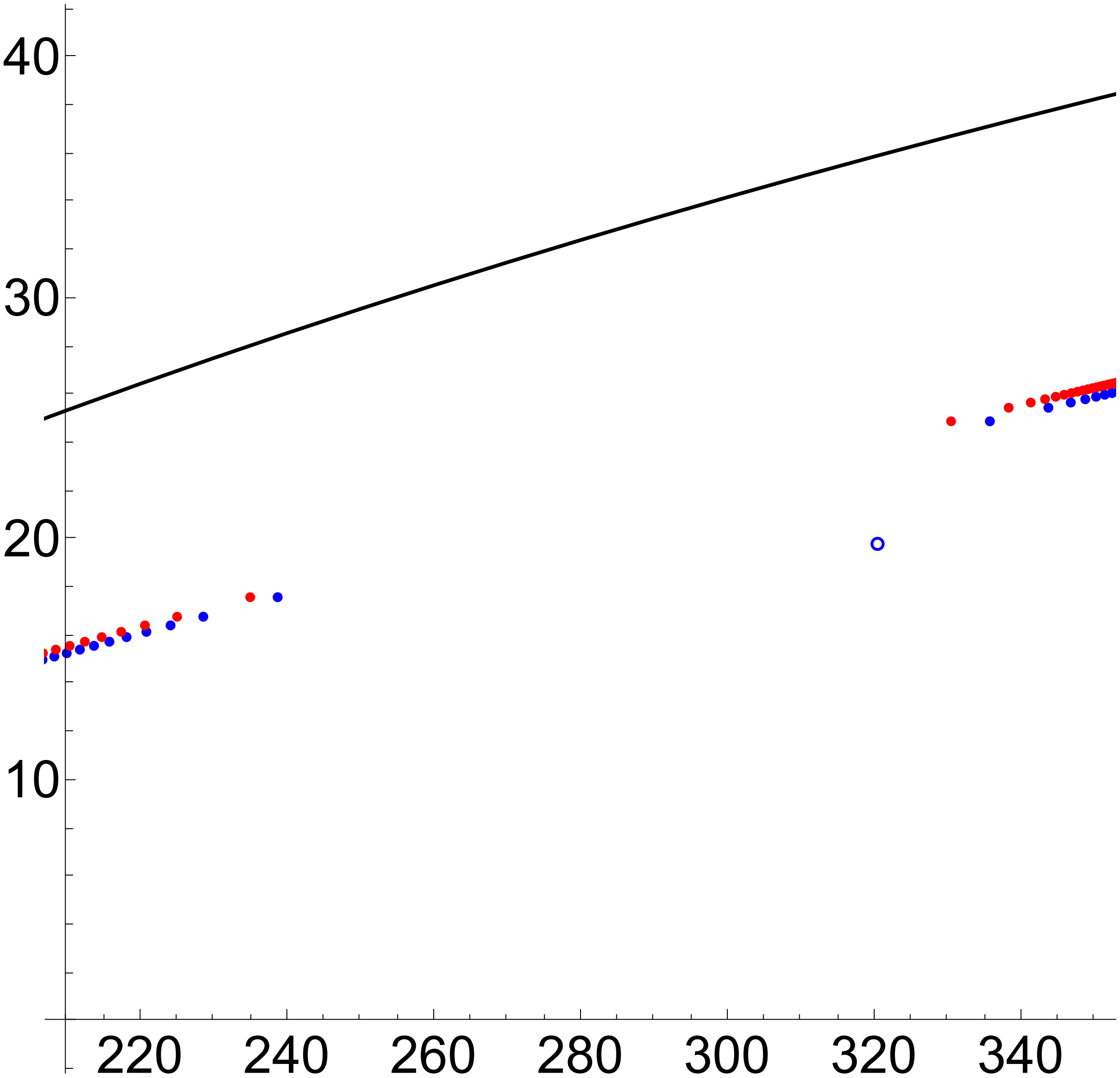


*In[•]:=*

```
(*Show[fmAciP1, McikMP1, McikMP2, McikMP3,
 McikMP4, McikMP5, McikMP6, PlotRange → All,
 AxesStyle → Directive[Black, 28], PlotStyle → {Black, Thick} ]*)
```

*In[•]:=*

```
(*Show[fmAciP1, MciAvP1, MciAvP2, MciAvP3,
 MciAvP4, MciAvP5, MciAvP6, PlotRange → All,
 AxesStyle → Directive[Black, 28], PlotStyle → {Black, Thick} ]*)
```

#### Check that true areole mean ci’s recover true material properties gm, giasc

*In[•]:=*

```
ListPlot[Transpose[{NRMSEUT, MgmkErrt}],
 AxesStyle → Directive[Black, 28], PlotRange → All, PlotStyle → {Black, Thick},
 ImageSize → 600, AspectRatio → 1, AxesOrigin → {0, 0}]
```

*Out[•]=*

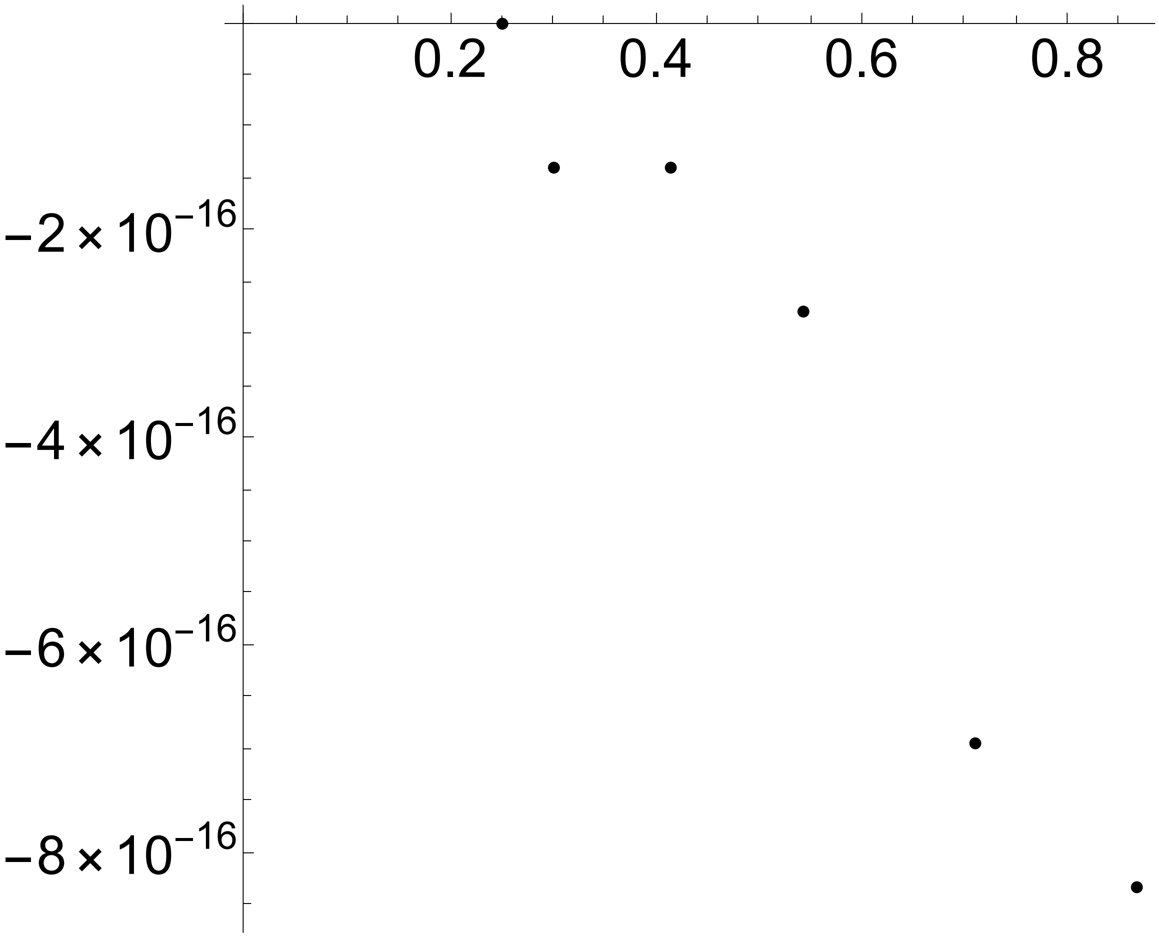

*In[•]:=*

```
ListPlot[Transpose[{NRMSEUT, MgiasckErrt}],
 AxesStyle → Directive[Black, 28], PlotRange → All, PlotStyle → {Black, Thick},
 ImageSize → 600, AspectRatio → 1, AxesOrigin → {0, 0}]
```

*Out[•]=*

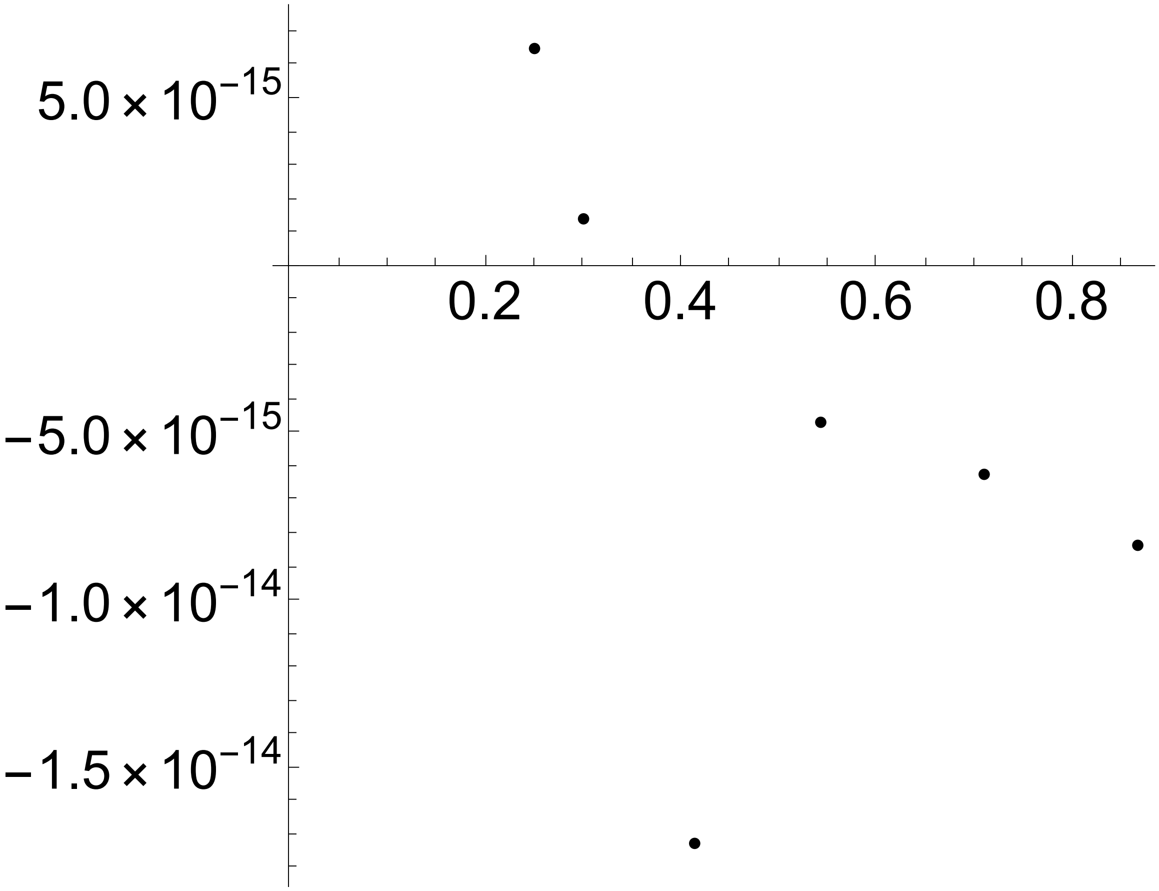

#### Errors in GX inferred ci (using ciL=clow) versus true areole means

*In[•]:=*

```
ListPlot[Transpose[{NRMSEUT, -ciUErrt}],
 AxesStyle → Directive[Black, 28], PlotRange → All, PlotStyle → {Black, Thick},
 ImageSize → 600, AspectRatio → 1, AxesOrigin → {0.125, 0}]
```

*Out[•]=*

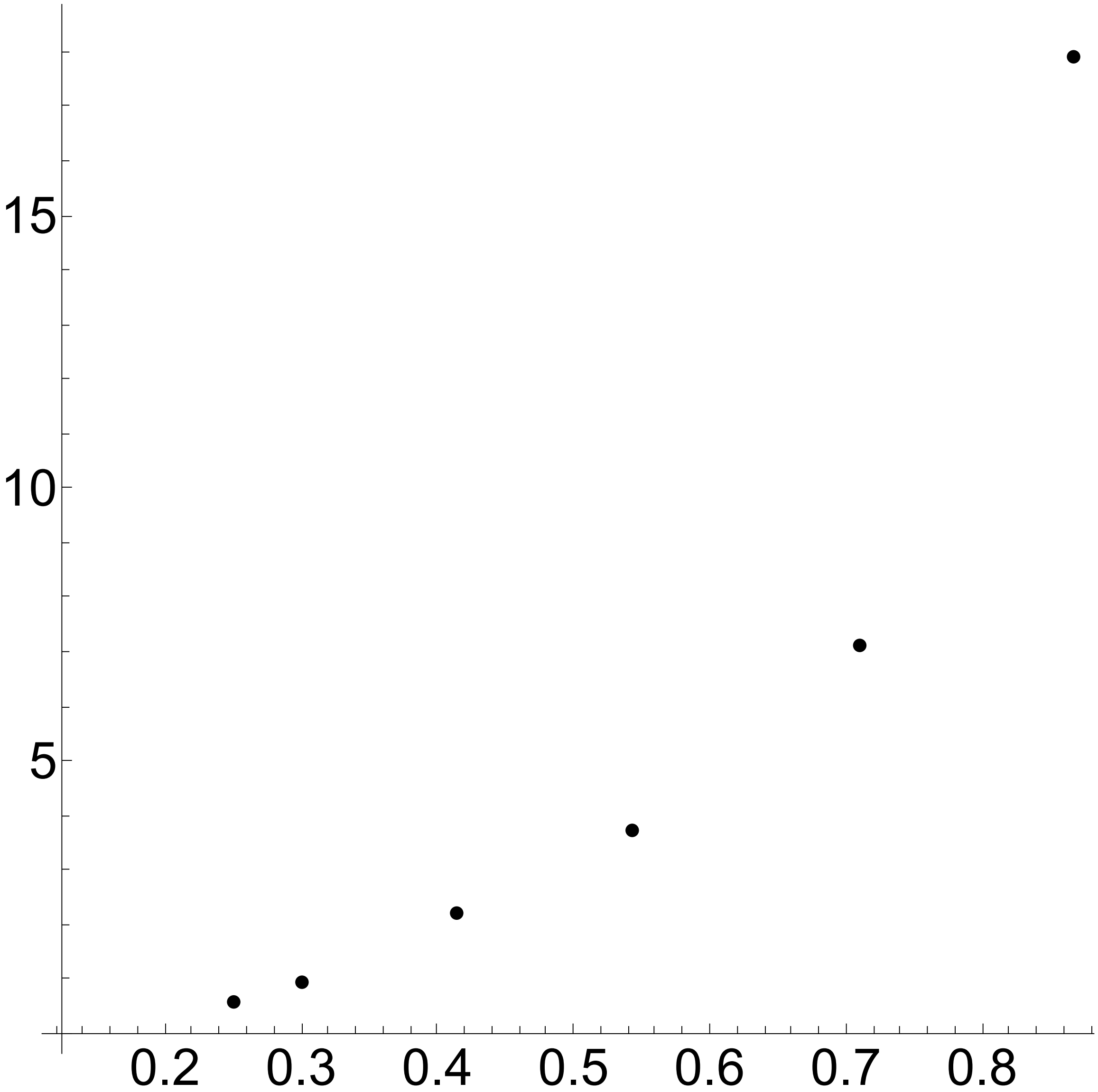

#### Errors in GX inferred conductances versus true (specified) properties

*In[•]:=*

```
ListPlot[Transpose[{NRMSEUT, -gsuErrt}],
 AxesStyle → Directive[Black, 28], PlotStyle → {Black, Thick},
 PlotRange → All, ImageSize → 600, AspectRatio → 1, AxesOrigin → {0, 0}]
(* Unlike gsu gsET is not the true stomatal average,
so correcting it to the A/ci curve as this does is a less interesting -
 "difference from expected value" by true A/ci relation.  *)
```

*Out[•]=*

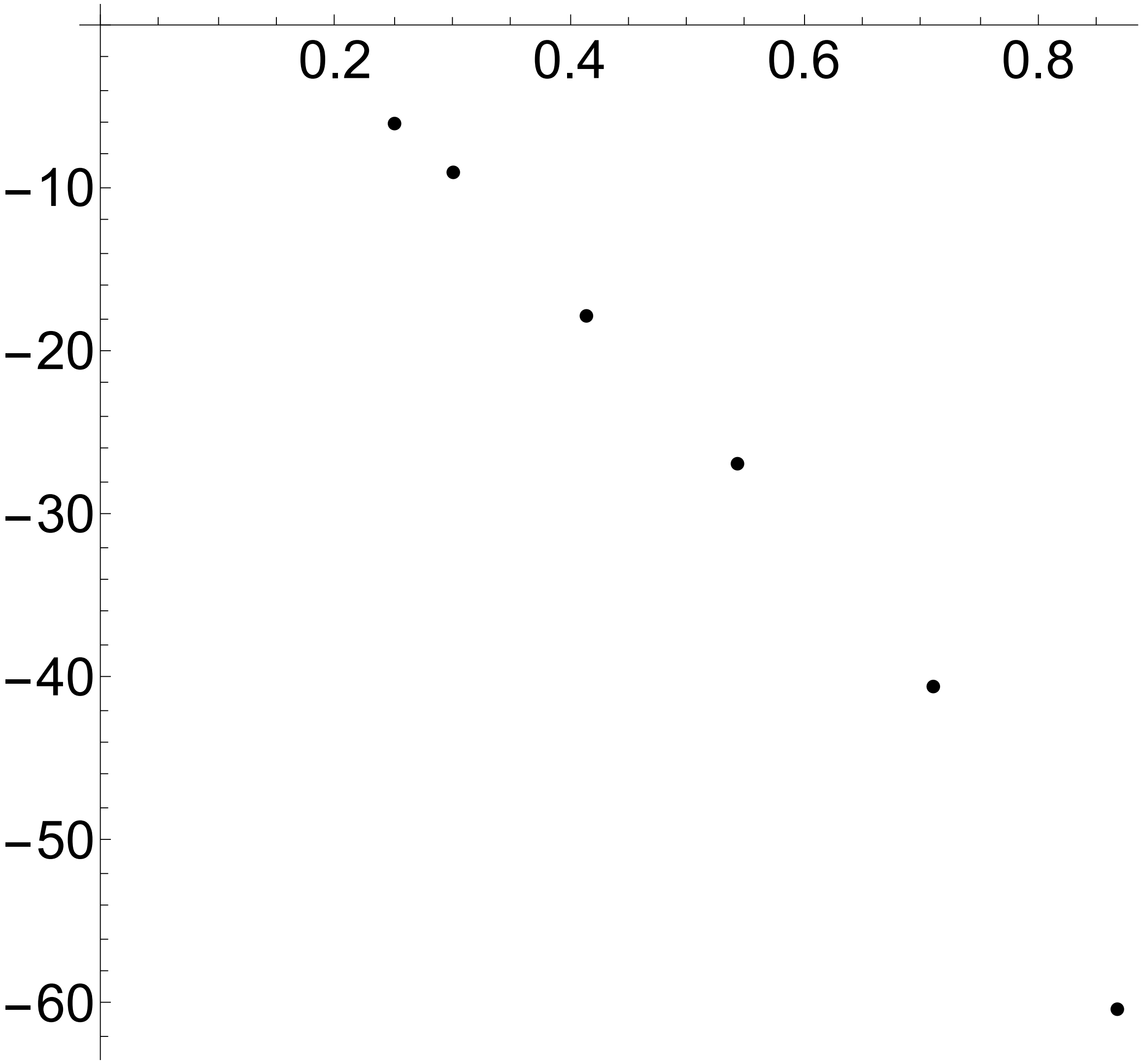

*In[•]:=*

```
ListPlot[Transpose[{NRMSEUT, gsErrt}],
 AxesStyle → Directive[Black, 28], PlotStyle → {Black, Thick},
 PlotRange → All, ImageSize → 600, AspectRatio → 1, AxesOrigin → {0, -45}]
(* This is the arror in 'observed by GX' gsET relative to gsu*)
```

*Out[•]=*

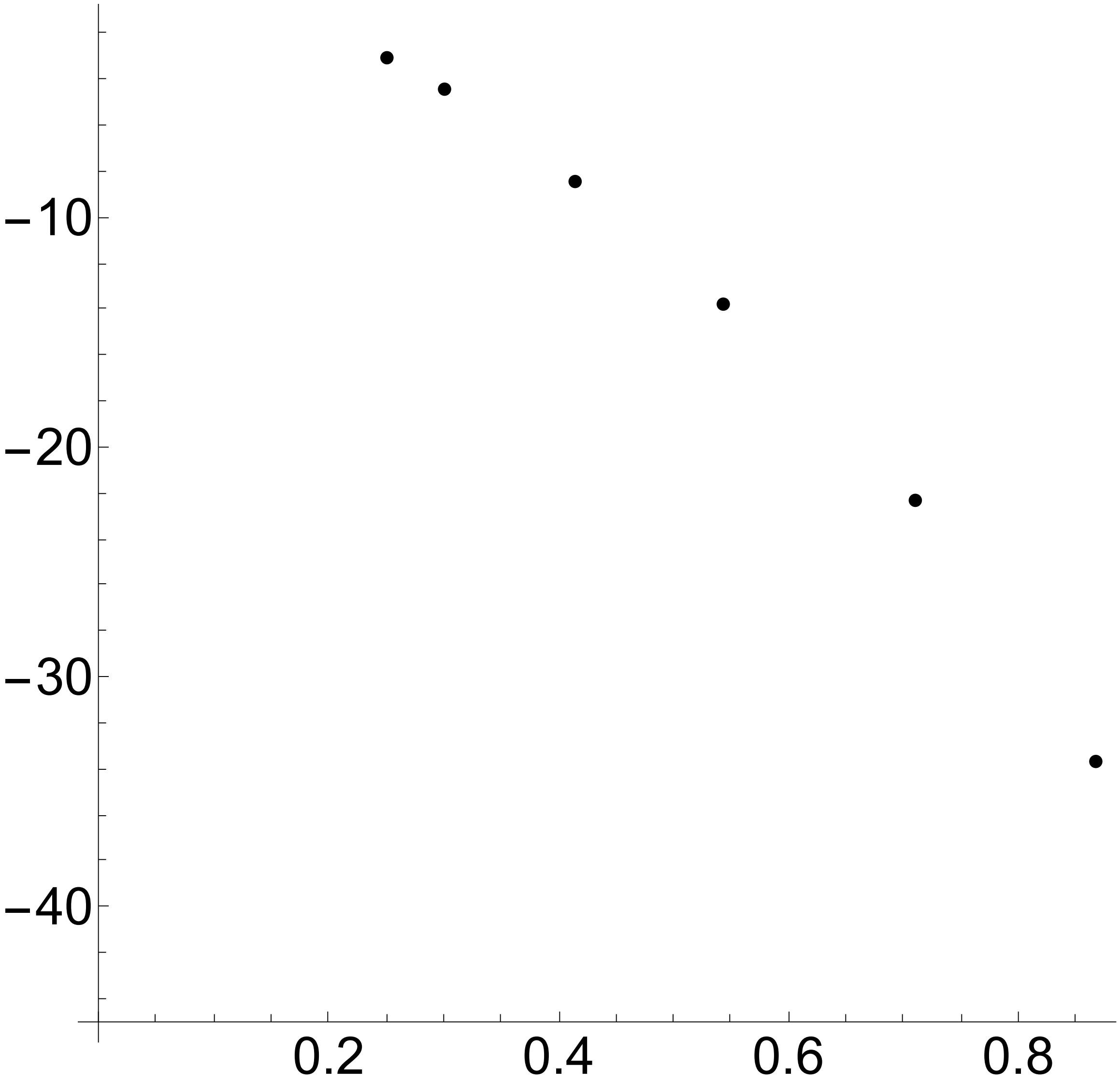

*In[•]:=*

```
ListPlot[Transpose[{NRMSEUT, -OgmErrt}],
 AxesStyle → Directive[Black, 28], PlotRange → All, PlotStyle → {Black, Thick},
 ImageSize → 600, AspectRatio → 1, AxesOrigin → {0.125, -50}]
```

*Out[•]=*

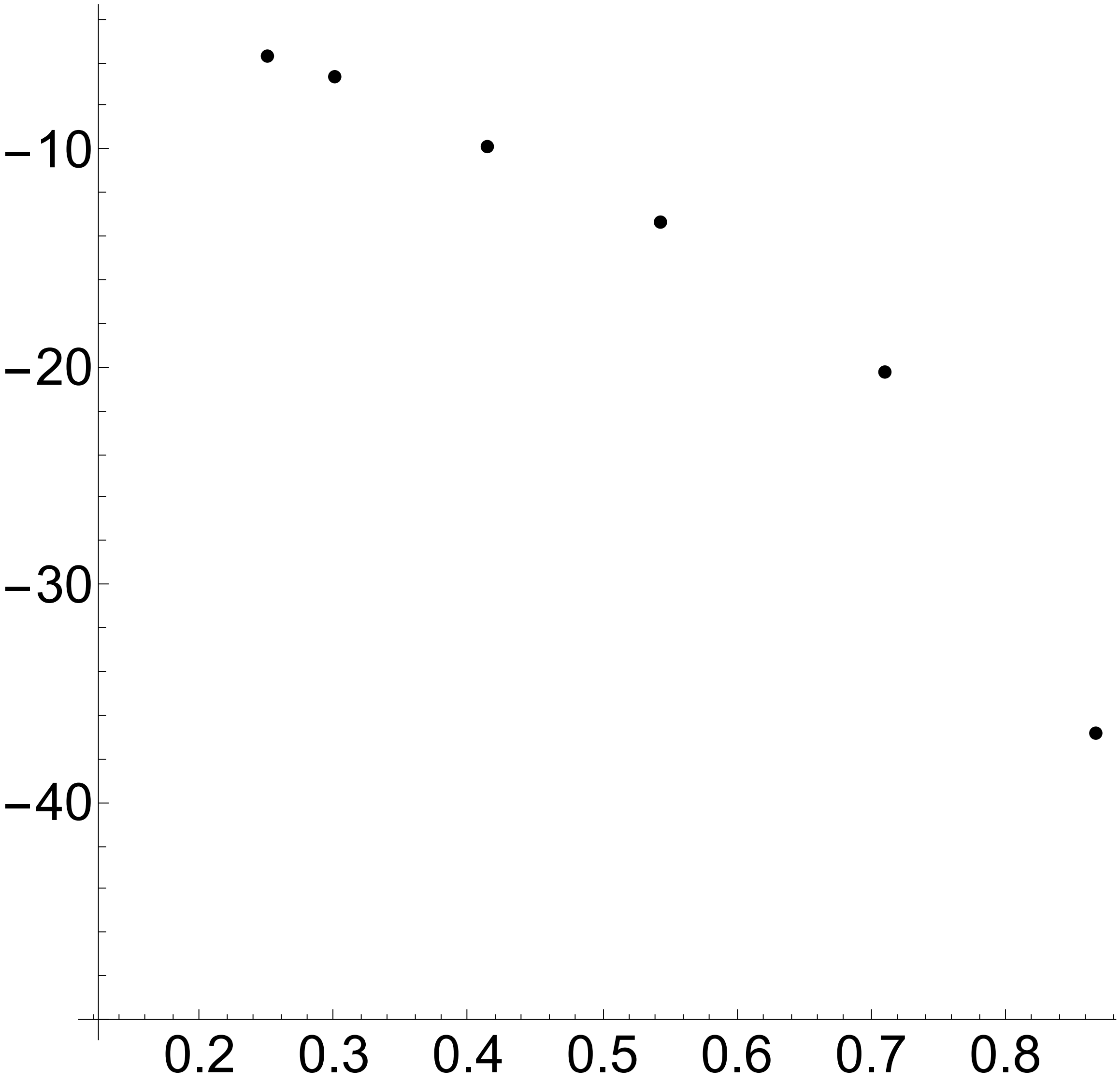
