## Supplementary material for "Ghosts in the machine: Shifting distributions of temperature and stomatal aperture manifest as artifactual behavior in leaf gas exchange variables": Notes S3

```
In[•]:= Remove["Global`*"]
```

### Model Summary

Hypostomatous solution of independent flux solution with E net ternary effects and cuticular transpiration.

When doing gas ex for this experiment (lowA=0) what you see is A and ciu, so State 1 builds an ‘effective’ A/ci curve with a reference distribution. Model uses Farquhar model as a function of chloroplast ci (cc). Uses amphistomatous ci model with lower surface gs set to zero to solve for internal ci gradient. For Ohmic quantities calculated from GX, there is no way to estimate gias as there is for two cuvette experiment on amphistomatous leaves, so it is folded into gm by defining the latter as the proportionality equal to A/(ci-cc). Note that arbitrarily “upper” is the stomatal bearing surface, but A is uniform through thickness so it does not matter.

In[•]:= $Av = \dfrac{vcm\,(cc - \Gamma)}{\text{Abs}[cc] + Kc\left(1 + \frac{O2}{Ko}\right)} - Rd;$ (*c limited *)

In[•]:= $Aj = \dfrac{J\,(cc - \Gamma)}{4\,(\text{Abs}[cc] + 2\,\Gamma)} - Rd;$ (*c saturated EJ limited *)

#### Dummy variables for the surface conductances of an areole and comp specific A

```
In[•]:= gu;(* water units, converted to c unitsin solution,
        gs upper, scale to whole leaf when pasing to
          solution to match Farquhar model scale of vcmax: mol/m2/s *)

In[•]:= gl;(* water units, converted to c unitsin solution,
        gs lower, scale to whole leaf when pasing to
          solution to match Farquhar model scale of vcmax: mol/m2/s *)

In[•]:= A; (* scaled to whole leaf,
        so divide total across all areoles by num of areoles Anum.*)

In[•]:= cl;

In[•]:= cu;
```

#### Non-Dimensional parameters

*In[•]:=* $\Delta c = 1.6\,\dfrac{A\,\tau\,L}{\phi\ cD}$ ; (* char mol frac diff, if all A diffused whole thickness. Small! *)

*In[•]:=* $cU = \dfrac{cu}{\Delta c}$; (* upper cuvette co2 versus drop across leaf if all A diffused across whole leaf: say 400/40 umol *)

$cL = \dfrac{cl}{\Delta c}$;

$BU = \dfrac{gu\,\tau\,L}{\phi\ cD}$; (*ratio of upper gs to g for ias, say 800 vs 500 mmol/m2/s *)

$BL = \dfrac{gl\,\tau\,L}{\phi\ cD}$;

#### Dimensional Solution: CO2 concentration profile in mol/mol for an areole based on observed surface conductances and A

*In[•]:=* $a1 = BU\,\dfrac{BL\,BU\,cU + BU\,cU + BL\,cL - 0.5\,BL - 1}{(BL\ BU + BU + BL)} - BU\,cU$;

*In[•]:=* $a2 = \dfrac{BU\,cU + BL\,cL - 0.5\,BL + BL\,BU\,cU - 1}{(BL\ BU + BU + BL)}$;

*In[•]:=* $c[gu\_, gl\_, A\_] := \text{Evaluate}\left[\Delta c\left(\dfrac{z\wedge 2}{2\,L\wedge 2} + a1\,\dfrac{z}{L} + a2\right)\right]$

(* mol/mol CO2 *)

#### State colors for distributions plots

*In[•]:=*

```
clist = {Black, Blue, Green, Red, Orange, Magenta};
```

### 1. Create bimodal distribution of stomatal conductances as function of instances on y axis

#### Specify upper and lower gs distributions (normalized to leaf area), alignment (1,0), and # of areoles for discretization (Anum)

*In[•]:=*

```
State = 1;
align = alignlist〚State〛;
(* set alighment to 1 for upper low matched to lower low gs,
or 0 for upper low matched to lower high gs *)
(* number of areoles *)
```

*In[•]:=*

```
ToExpression["γu=" <> "Dsu" <> ToString[Evaluate[State]]]
```

*Out[•]=*

$$2.65962\, e^{-22.2222\,(-0.6+x)^2}$$

*In[•]:=*

```
ToExpression["γl=" <> "Dsl" <> ToString[Evaluate[State]]]
```

*Out[•]=*

0.01

#### Find normalization condition: Laisk eq 4 such that y axis is proportion of all stomata/leaf area characterized by that conductance value given by the x axis

*In[•]:=*

$$\text{norm} = \text{Re}\left[\int_0^\infty \gamma u \, dx\right]$$

*Out[•]=*

0.999968

*In[•]:=*

```
γun = γu / norm
```

*Out[•]=*

$$2.6597\, e^{-22.2222\,(-0.6+x)^2}$$

*In[•]:=*

$$\text{Re}\left[\int_0^\infty \gamma un \, dx\right]$$

*Out[•]=*

1.

```
In[•]:= p = Plot[ɣun, {x, 0, xrange}, PlotRange → All, PlotStyle → {clist⟦State⟧, Thick}]
```

Out[•]=

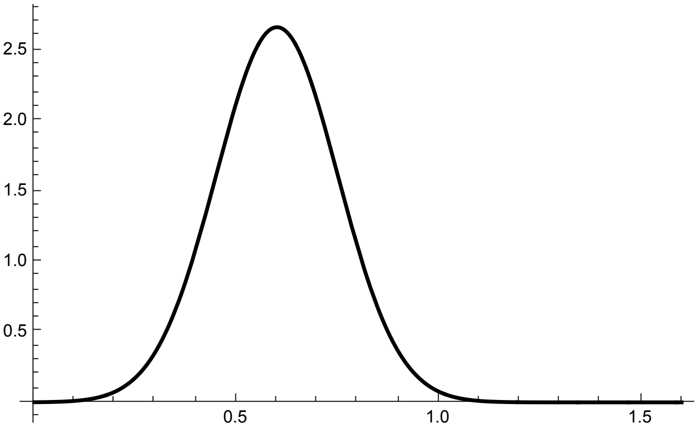


#### What is the mean values of this distribution of conductances?

In[•]:= $\text{gsu} = \text{Re}\left[\int_0^{\infty} \gamma\text{un}\; x \, dx\right]$

Out[•]=

0.60002

#### Try to discretize gs; first find the bounding gs values from low to high that describe equal fractions of leaf area

##### Check upper and lower individual areole fluxes of CO2:

```
In[•]:= AUksol = Table[0, Anum];
        ALksol = Table[0, Anum];
        Do[AUksol〚i〛 = gdisc〚i〛/1.6 (cu - ciUk〚i〛) /. cu → calist〚8〛, {i, 1, Anum}];
        Do[ALksol〚i〛 = gdiscl〚i〛/1.6 (clow - ciLk〚i〛), {i, 1, Anum}];
        AUksol 10^6 Anum;
        ALksol 10^6 Anum;
        (AUksol + ALksol) 10^6 Anum;
        Total[ALksol] (* Expected value zero *)

Out[•]=
        0.

In[•]:=
```

---

### Find Ohmic Equivalent terms as observed by gas exchange (assuming here than ct, ctk=0 so all fluxes over upper surface only.)

```
In[•]:= AkGT = Total[Aktot];
        (* Gas ex measures total CO2 flux into leaf: for some experiments lower
           is net zero aso thia represents total CO2 into upper surface *)
```

##### Ohmic model ci,u based on observed upper surface gx (AkGT, gsu)

```
In[•]:= Ocui = cu - 1.6 AkGT / gsu /. cu → calist〚8〛
Out[•]=
        0.000334569
```

#### Areole (true) ci measures and aggregates (mean across areoles ))

```
In[•]:= ciukM = Total[ciUk] / Anum;

In[•]:= cilkM = Total[ciLk] / Anum;

In[•]:= McckM = Total[cckM] / Anum ;(* mean of cc's across areoles *)

In[•]:= McikM = Total[cikM] / Anum; (* mean of average ci's across areoles *)

In[•]:= dcikM = Total[dcik] / Anum; (* average dci across all areoles *)
```

In[•]:=
```
Mgmk = AkGT / (McikM - McckM)
```

Out[•]=
```
0.2
```

In[•]:=
```
Mgiasck = AkGT / (3 (ciukM - McikM))
```

Out[•]=
```
1.57031
```

In[•]:=
```
MgmkErr = (gm - Mgmk) / gm;
MgiasckErr = (giasc - Mgiasck) / giasc;
```

##### Inverse modeling of Ohmic avg ci, ciu, cc from true FM fed A averaged across leaf surface and true gm, giasc compared to areole mean quantities: Expected to hold for all sims (Check) as products of areole specific properties with constants (gm, giasc) should be well-behaved.

In[•]:=
```
MccAv = cc /. FindRoot[AkGT == Av, {cc, McckM}]
```

Out[•]=
```
0.000202504
```

In[•]:=
```
MciAv = MccAv + AkGT / gm
```

Out[•]=
```
0.000325188
```

In[•]:=
```
MciAVErr = 100 (McikM - MciAv) / McikM
```

Out[•]=
```
0.052855
```

In[•]:=
```
MciuAv = MciAv + AkGT / (3 giasc)
```

Out[•]=
```
0.000330396
```

In[•]:=
```
MciuAvErr = 100 (ciukM - MciuAv) / ciukM
```

Out[•]=
```
0.0520222
```

##### Ohmic gm inference based on current observed gias,c AkGT and inverted FM to get Ohmic cc (MccAv)

In[•]:=
```
Ogm = AkGT / (Ocui - MccAv)
```

Out[•]=
```
0.185792
```

##### Ohmic errors relative to true areole means: This comparison is valid if areole means behave well above

```
In[•]:= ciUErr = 100 (ciukM - Ocui) / ciukM
            (* Percent error of upper ci calculated gas ex vs true areole mean value *)
Out[•]=
        -1.21044

In[•]:= gsuErr = 100 (gsu - (1.6 AkGT / (cu - MciuAv))) / gsu /.
          cu → calist〚8〛 (* Percent error in gsu relative to value
            that gives correct Fm expected value in OHmic calculation. *)
Out[•]=
        5.99579

In[•]:= OgmErr = 100 (gm - Ogm) / gm
Out[•]=
        7.10387
```

#### Plot A/ci results

```
In[•]:= fmcc = 10^-6 Table[10 i, {i, 1, 40}];

In[•]:= fmA = Av /. cc → fmcc;

In[•]:= fmAcc = Transpose[{fmcc, fmA}];
        fmAccP = ListPlot[fmAcc, PlotStyle → Black, Joined → True];
        (* True Farquhar model A/ci relation at areole scale *)

In[•]:= OcuiP = ListPlot[{{Ocui, AkGT}}, PlotStyle → Blue]; (* gas x cui *)

In[•]:= McckMP = ListPlot[{{McckM, AkGT}}, PlotStyle → Green];
        (* Measured A vs actual mean areole average ci*)

In[•]:= MccAvP = ListPlot[{{MccAv, AkGT}}, PlotStyle → Black];
        (* Measured A vs FM Av inverse cc*)
```

*In[•]:=*

```
Show[McckMP, MccAvP] (*Black dot should cover green dot*)
```

*Out[•]=*

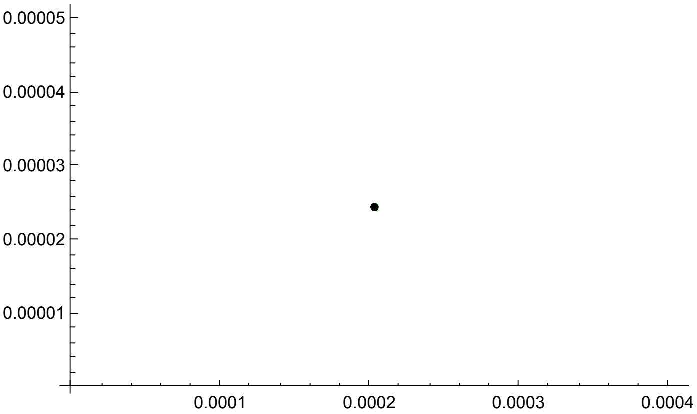


*In[•]:=*

```
Show[fmAccP, OcuiP, MccAvP] (* Black is Fm cc, Blue dot is GX value ciu *)
```

*Out[•]=*

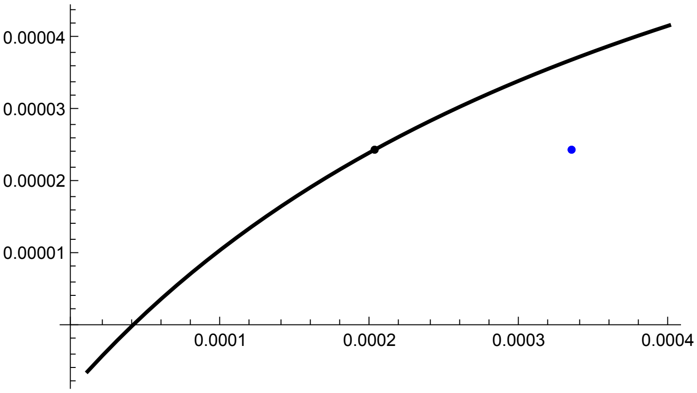


#### Scaled A/ci curves at areole scale: ‘acik’ is areole avg ci and A from solution so should follow FM; aciUk is ciU vs sum of upper and lower fluxes (should be equal to Aksol).

*In[•]:=*

```
Acik = Transpose[{10^6 cikM, 10^6 Aksol}];
AciUk = Transpose[{10^6 ciUk, 10^6 Anum Aktot}];
AUciUk = Transpose[{10^6 ciUk, 10^6 Anum AUksol}];
```

*In[•]:=*

```
AcikP = ListPlot[Acik, PlotStyle → {Red, Thick}];
```

*In[•]:=*

```
AciUkP = ListPlot[AciUk, PlotStyle → {Blue, Thick}];
```

*In[•]:=*

```
AUciUkP = ListPlot[AUciUk, PlotStyle → {Magenta, Thick}];
```

*In[•]:=*

```
scfmAci = Transpose[{10^6 fmcc, 10^6 fmA}];
scfmAciP = ListPlot[scfmAci, PlotStyle → {Black, Thick}, Joined → True];
(* True Farquhar model A/ci relation at areole scale *)
```

*In[•]:=*

```
scOcuiP = ListPlot[{{10^6 Ocui, 10^6 AkGT}},
   PlotStyle → Blue, PlotMarkers → "OpenMarkers"]; (* gas x cui *)
```

*In[•]:=*

```
Show[scfmAciP, AUciUkP, AciUkP, AcikP, scOcuiP, PlotRange → All, AxesOrigin → {0, 0},
 AxesStyle → Directive[Black, 28], ImageSize → 600, AspectRatio → 1]
```

*Out[•]=*

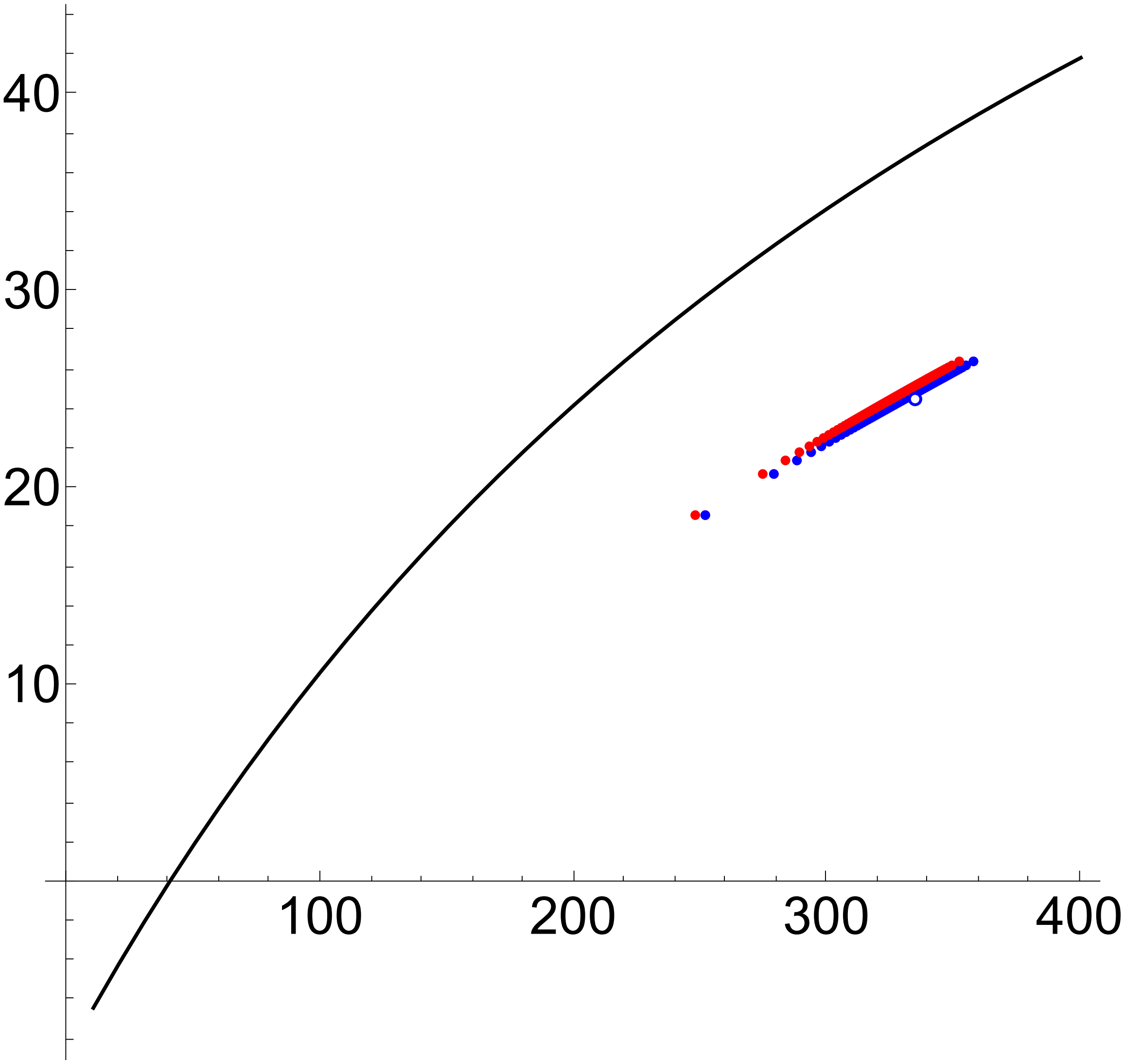


#### Build A Ociu curve from all solutions

*In[•]:=*

```
sol〚1〛;
```

*In[•]:=*

```
AllOcui = Table[0, Length[calist]];

AllAkGT = Table[0, Length[calist]];
```

*In[•]:=*

```
Do[ca = calist〚j〛;
  Aksol = Ak /. sol〚j〛 /. cu → calist〚j〛;
  fcsol = fc /. sol〚j〛 /. cu → calist〚j〛;
  ciUk = fcsol /. z → 0 /. cu → calist〚j〛;
  ciLk = fcsol /. z → L /. cu → calist〚j〛;
  clow = cl /. sol〚j〛 /. cu → calist〚j〛;
  AkGT = Total[Aksol] / Anum;
  Ocui = cu - 1.6 AkGT / (gsu + gsl) (* Ohmic upper ci*) /. cu → calist〚j〛;
  AllOcui〚j〛 = Ocui;
  AllAkGT〚j〛 = AkGT;
  OAciu = Transpose[{AllOcui, AllAkGT}], {j, 1, Length[calist]}];
```

*In[•]:=*

```
OAciuP = ListPlot[OAciu, PlotStyle → Blue, Joined → True];
(* State 1 ref curve gasx cui *)
```

Black line is Farquhar model and areole scale true relation, Red is gas ex A/ci based on Ohmic ci_avg using Ogiasc, Blue is Ohmic A/ciu.

*In[•]:=*

```
Show[OAciuP, fmAccP, PlotRange → All]
```

*Out[•]=*

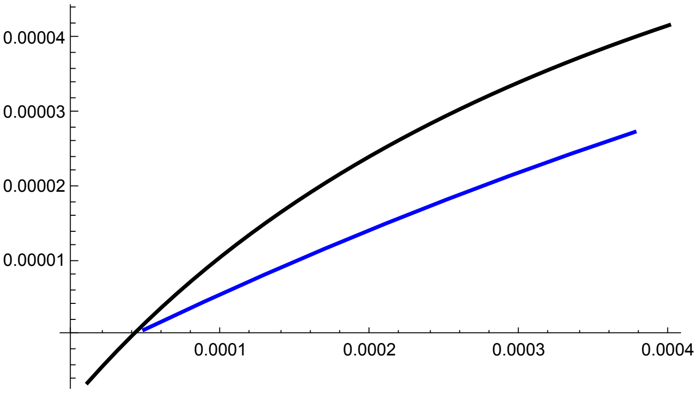


*In[•]:=*

```
Egs = gsu;
```

##### Accumulate Plots: avgciAciP and ciAciP are state 1 ref curves

*In[•]:=*

```
ToExpression["OAciuP" <> ToString[Evaluate[State]] <> " = OAciuP "];
(* Aciu curve from state of choice BLUE *)
ToExpression["fmAccP" <> ToString[Evaluate[State]] <> " = fmAccP "];
(* Aci curve Farquhar model for kth areole ci, BLACK *)
ToExpression["OcuiP" <> ToString[Evaluate[State]] <> " = OcuiP "];
(*Point data: A vs  Ohmic (gas ex) upper  ci, BLUE *)
ToExpression["McckMP" <> ToString[Evaluate[State]] <> " = McckMP "];
(*Point data: A vs true mean areole avg ci, GREEN *)
ToExpression["MccAvP" <> ToString[Evaluate[State]] <> " = MccAvP "];
(*Point data: A vs FM Av inverse ci, BLACK *)
ToExpression["p" <> ToString[Evaluate[State]] <> " = p "];
(* Upper pdf distribution gs *)
ToExpression["pd" <> ToString[Evaluate[State]] <> " = pd "];
(* Lower pdf distribution gs *)
ToExpression["pu" <> ToString[Evaluate[State]] <> " = pu "];
(* Upper areole distribution gs *)
ToExpression["pl" <> ToString[Evaluate[State]] <> " = pl "];
(* Lower areole distribution gs *)
ToExpression["pT" <> ToString[Evaluate[State]] <> " = pT "];
(* Total areole distribution added in parallel gs
 for water loss CO2 gain  and not for inert gas transit *)
```

##### Accumulate Data

*In[•]:=*

```
ToExpression["gmd" <> ToString[Evaluate[State]] <> " = gmd "];
ToExpression["γtd" <> ToString[Evaluate[State]] <> " = γtd "];
ToExpression["AkGT" <> ToString[Evaluate[State]] <> " = AkGT "];
ToExpression["Egs" <> ToString[Evaluate[State]] <> " = Egs "];
ToExpression["LFA" <> ToString[Evaluate[State]] <> " = LFA "];
ToExpression["LFAErr" <> ToString[Evaluate[State]] <> " = LFAErr "];
ToExpression["ciUErr" <> ToString[Evaluate[State]] <> " = ciUErr "];
ToExpression["gsuErr" <> ToString[Evaluate[State]] <> " = gsuErr "];
ToExpression["NRMSEU" <> ToString[Evaluate[State]] <> " = NRMSEU "];
ToExpression["RMSEU" <> ToString[Evaluate[State]] <> " = RMSEU "];
ToExpression["OgmErr" <> ToString[Evaluate[State]] <> " = OgmErr "];
ToExpression["MgmkErr" <> ToString[Evaluate[State]] <> " = MgmkErr "];
ToExpression["MgiasckErr" <> ToString[Evaluate[State]] <> " = MgiasckErr"];
```

### 2. Create bimodal distribution of stomatal

### conductances as function of instances on y axis

#### Specify upper and lower gs distributions (normalized to leaf area), alignment (1,0), and # of areoles for discretization (Anum)

*In[•]:=*

```
State = 2;
align = alignlist⟦State⟧;
(* set alighment to 1 for upper low matched to lower low gs,
or 0 for upper low matched to lower high gs *)
(* number of areoles *)
```

*In[•]:=*

```
ToExpression["γu=" <> "Dsu" <> ToString[Evaluate[State]]]
```

*Out[•]=*

$$1.32981\, e^{-22.2222\,(-0.65+x)^2} + 1.32981\, e^{-22.2222\,(-0.5+x)^2}$$

*In[•]:=*

```
ToExpression["γl=" <> "Dsl" <> ToString[Evaluate[State]]]
```

*Out[•]=*

0.01

#### Find normalization condition: Laisk eq 4 such that y axis is proportion of all stomata/leaf area characterized by that conductance value given by the x axis

*In[•]:=*

$$\text{norm} = \text{Re}\left[\int_0^\infty \gamma u \, dx\right]$$

*Out[•]=*

0.999782

*In[•]:=*

```
γun = γu / norm
```

*Out[•]=*

$$1.00022 \left(1.32981\, e^{-22.2222\,(-0.65+x)^2} + 1.32981\, e^{-22.2222\,(-0.5+x)^2}\right)$$

*In[•]:=*

$$\text{Re}\left[\int_0^\infty \gamma un \, dx\right]$$

*Out[•]=*

1.

In[•]:=

```
p = Plot[γun, {x, 0, xrange}, PlotRange → All, PlotStyle → {clist〚State〛, Thick}]
```

Out[•]=

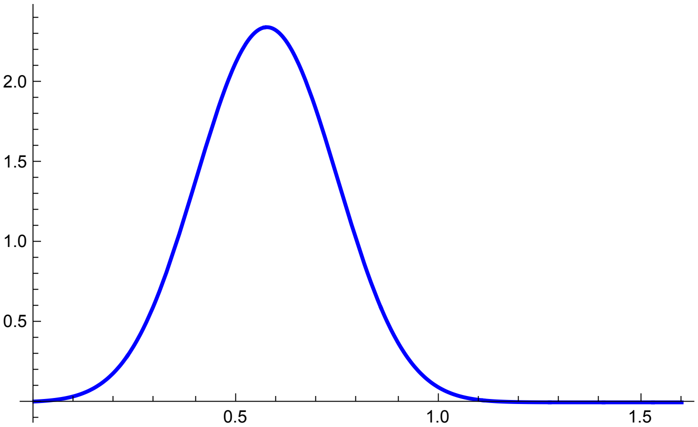


#### What is the mean values of this distribution of conductances?

In[•]:=

$$\text{gsu} = \text{Re}\left[\int_0^{\infty} \gamma\text{un}\, x \, dx\right]$$

Out[•]=

```
0.575134
```

#### Try to discretize gs; first find the bounding gs values from low to high that describe equal fractions of leaf area

In[•]:=

```
Clear[y]
```

In[•]:=

```
gint = Table[0, Anum];
```

In[•]:=

```
areole = Table[0, Anum];
```

In[•]:=

$$\text{Do}\Big[\text{sol} = \text{NSolve}\left[\int_0^{y} \gamma\text{un}\, dx == i / \text{Anum}, y, \text{Reals}\right];$$

```
 areole〚i〛 = i / Anum - (i - 1) / Anum;
 y = y /. sol;
 gint〚i〛 = y〚1〛;
 Clear[y], {i, 1, Anum - 1}]
```

In[•]:=

$$\text{SolL} = \text{NSolve}\left[\int_0^{y} \gamma\text{un}\, dx == .99999, y, \text{Reals}\right]$$

Out[•]=

```
{{y → 1.26641}}
```

In[•]:=

```
yL = y /. SolL
```

Out[•]=

```
{1.26641}
```

```
In[•]:= gint〚Anum〛 = yL〚1〛
Out[•]=
        1.26641
```

##### Find the average value of gs for each of these intervals and add cuticular conductance in parallel

```
In[•]:= gdisc = Table[0, Length[gint]];
```

In[•]:= $\text{gdisc}[\![1]\!] = \text{ctk} + \text{Re}\left[\int_{0}^{\text{gint}[\![1]\!]} \gamma\text{un}\ x\ dx\right]$

```
Out[•]=
        0.00139561
```

In[•]:= $\text{Do}\left[\text{gdisc}[\![i]\!] = \text{ctk} + \text{Re}\left[\int_{\text{gint}[\![i-1]\!]}^{\text{gint}[\![i]\!]} \gamma\text{un}\ x\ dx\right], \{i, 2, \text{Anum}\}\right]$

##### gdisc are the average conductances for each equal area patch of areole (1/L): sum them up to find the global average (equal weights add to 1)

In[•]:= $\sum_{i=1}^{\text{Anum}} \text{gdisc}[\![i]\!]$

```
Out[•]=
        0.575121
```

---

#### Lower surface

##### Try to discretize gs; first find the bounding gs values from low to high that describe equal fractions of leaf area

```
In[•]:= AvkMcc = 10^6 Av /. cc → cckM /. cu → calist〚8〛; (* areole scale Farquhar model *)
```

##### Find totals at leaf level for different representations of total A

```
In[•]:= 10^6 Total[Aksol] / Anum (* Areole  solutions for Ak *)
Out[•]=
        24.2486

In[•]:= 10^6 Total[Aktot] (* Sum upper and lower CO2 fluxes for each areole *)
Out[•]=
        24.2486

In[•]:= Total[AvkMcc] / Anum
         (* Areole scale Farquahr model mean, should be exactly Aktot *)
Out[•]=
        24.2486

In[•]:= 10^6 Av /. cc → Total[cckM] / Anum
           (* Farquhar model inverted at leaf scale based on average areole mean ci *)
Out[•]=
        24.2814
```

##### Check upper and lower individual areole fluxes of CO2:

*In[•]:=*

```
AUksol = Table[0, Anum];
ALksol = Table[0, Anum];
Do[AUksol〚i〛 = gdisc〚i〛/1.6 (cu - ciUk〚i〛) /. cu → calist〚8〛, {i, 1, Anum}];
Do[ALksol〚i〛 = gdiscl〚i〛/1.6 (clow - ciLk〚i〛), {i, 1, Anum}];
AUksol 10^6 Anum;
ALksol 10^6 Anum;
(AUksol + ALksol) 10^6 Anum;
Total[ALksol] (* Expected value zero *)
```

*Out[•]=*

```
0.
```

*In[•]:=*

---

### Find Ohmic Equivalent terms as observed by gas exchange (assuming here than ct, ctk=0 so all fluxes over upper surface only.)

*In[•]:=*

```
AkGT = Total[Aktot];
(* Gas ex measures total CO2 flux into leaf: for some experiments lower
   is net zero aso thia represents total CO2 into upper surface *)
```

##### Ohmic model ci,u based on observed upper surface gx (AkGT, gsu)

*In[•]:=*

```
Ocui = cu - 1.6 AkGT / gsu /. cu → calist〚8〛
```

*Out[•]=*

```
0.00033254
```

#### Areole (true) ci measures and aggregates (mean across areoles ))

*In[•]:=*

```
ciukM = Total[ciUk] / Anum;
```

*In[•]:=*

```
cilkM = Total[ciLk] / Anum;
```

*In[•]:=*

```
McckM = Total[cckM] / Anum ;(* mean of cc's across areoles *)
```

*In[•]:=*

```
McikM = Total[cikM] / Anum; (* mean of average ci's across areoles *)
```

*In[•]:=*

```
dcikM = Total[dcik] / Anum; (* average dci across all areoles *)
```

```
In[•]:= Mgmk = AkGT / (McikM - McckM)
Out[•]=
        0.2

In[•]:= Mgiasck = AkGT / (3 (ciukM - McikM))
Out[•]=
        1.57031

In[•]:= MgmkErr = (gm - Mgmk) / gm;
        MgiasckErr = (giasc - Mgiasck) / giasc;
```

##### Inverse modeling of Ohmic avg ci, ciu, cc from true FM fed A averaged across leaf surface and true gm, giasc compared to areole mean quantities: Expected to hold for all sims (Check) as products of areole specific properties with constants (gm, giasc) should be well-behaved.

```
In[•]:= MccAv = cc /. FindRoot[AkGT == Av, {cc, McckM}]
Out[•]=
        0.000199984

In[•]:= MciAv = MccAv + AkGT / gm
Out[•]=
        0.000321227

In[•]:= MciAVErr = 100 (McikM - MciAv) / McikM
Out[•]=
        0.0890438

In[•]:= MciuAv = MciAv + AkGT / (3 giasc)
Out[•]=
        0.000326375

In[•]:= MciuAvErr = 100 (ciukM - MciuAv) / ciukM
Out[•]=
        0.0876407
```

##### Ohmic gm inference based on current observed gias,c AkGT and inverted FM to get Ohmic cc (MccAv)

```
In[•]:= Ogm = AkGT / (Ocui - MccAv)
Out[•]=
        0.182932
```

##### Ohmic errors relative to true areole means: This comparison is valid if areole means behave well above

```
In[•]:= ciUErr = 100 (ciukM - Ocui) / ciukM
          (* Percent error of upper ci calculated gas ex vs true areole mean value *)
Out[•]=
        -1.79969

In[•]:= gsuErr = 100 (gsu - (1.6 AkGT / (cu - MciuAv))) / gsu /.
          cu → calist〚8〛 (* Percent error in gsu relative to value
            that gives correct Fm expected value in OHmic calculation. *)
Out[•]=
        8.37372

In[•]:= OgmErr = 100 (gm - Ogm) / gm
Out[•]=
        8.53414
```

#### Plot A/ci results

```
In[•]:= fmcc = 10^-6 Table[10 i, {i, 1, 40}];

In[•]:= fmA = Av /. cc → fmcc;

In[•]:= fmAcc = Transpose[{fmcc, fmA}];
        fmAccP = ListPlot[fmAcc, PlotStyle → Black, Joined → True];
        (* True Farquhar model A/ci relation at areole scale *)

In[•]:= OcuiP = ListPlot[{{Ocui, AkGT}}, PlotStyle → Blue]; (* gas x cui *)

In[•]:= McckMP = ListPlot[{{McckM, AkGT}}, PlotStyle → Green];
        (* Measured A vs actual mean areole average ci*)

In[•]:= MccAvP = ListPlot[{{MccAv, AkGT}}, PlotStyle → Black];
        (* Measured A vs FM Av inverse cc*)
```

*In[•]:=*

```
Show[McckMP, MccAvP] (*Black dot should cover green dot*)
```

*Out[•]=*

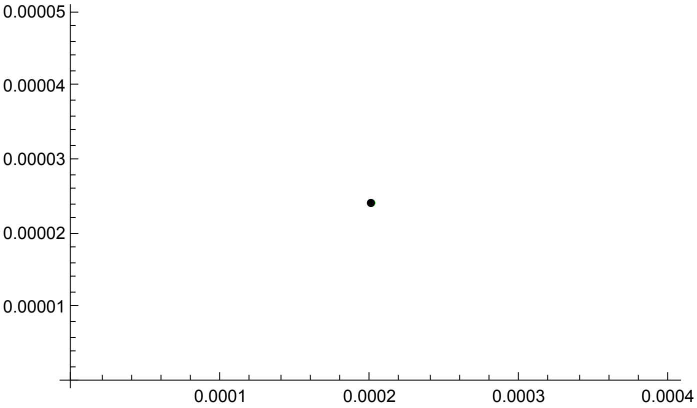


*In[•]:=*

```
Show[fmAccP, OcuiP, MccAvP] (* Black is Fm cc, Blue dot is GX value ciu *)
```

*Out[•]=*

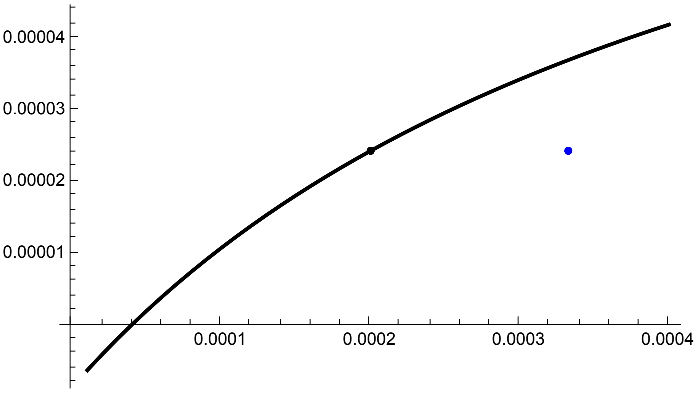


#### Scaled A/ci curves at areole scale: ‘acik’ is areole avg ci and A from solution so should follow FM; aciUk is ciU vs sum of upper and lower fluxes (should be equal to Aksol).

*In[•]:=*

```
Acik = Transpose[{10^6 cikM, 10^6 Aksol}];
AciUk = Transpose[{10^6 ciUk, 10^6 Anum Aktot}];
AUciUk = Transpose[{10^6 ciUk, 10^6 Anum AUksol}];
```

*In[•]:=*

```
AcikP = ListPlot[Acik, PlotStyle → {Red, Thick}];
```

*In[•]:=*

```
AciUkP = ListPlot[AciUk, PlotStyle → {Blue, Thick}];
```

*In[•]:=*

```
AUciUkP = ListPlot[AUciUk, PlotStyle → {Magenta, Thick}];
```

*In[•]:=*

```
scfmAci = Transpose[{10^6 fmcc, 10^6 fmA}];
scfmAciP = ListPlot[scfmAci, PlotStyle → {Black, Thick}, Joined → True];
(* True Farquhar model A/ci relation at areole scale *)
```

*In[•]:=*

```
scOcuiP = ListPlot[{{10^6 Ocui, 10^6 AkGT}},
   PlotStyle → Blue, PlotMarkers → "OpenMarkers"]; (* gas x cui *)
```

*In[•]:=*

```
Show[scfmAciP, AUciUkP, AciUkP, AcikP, scOcuiP, PlotRange → All, AxesOrigin → {0, 0},
 AxesStyle → Directive[Black, 28], ImageSize → 600, AspectRatio → 1]
```

*Out[•]=*

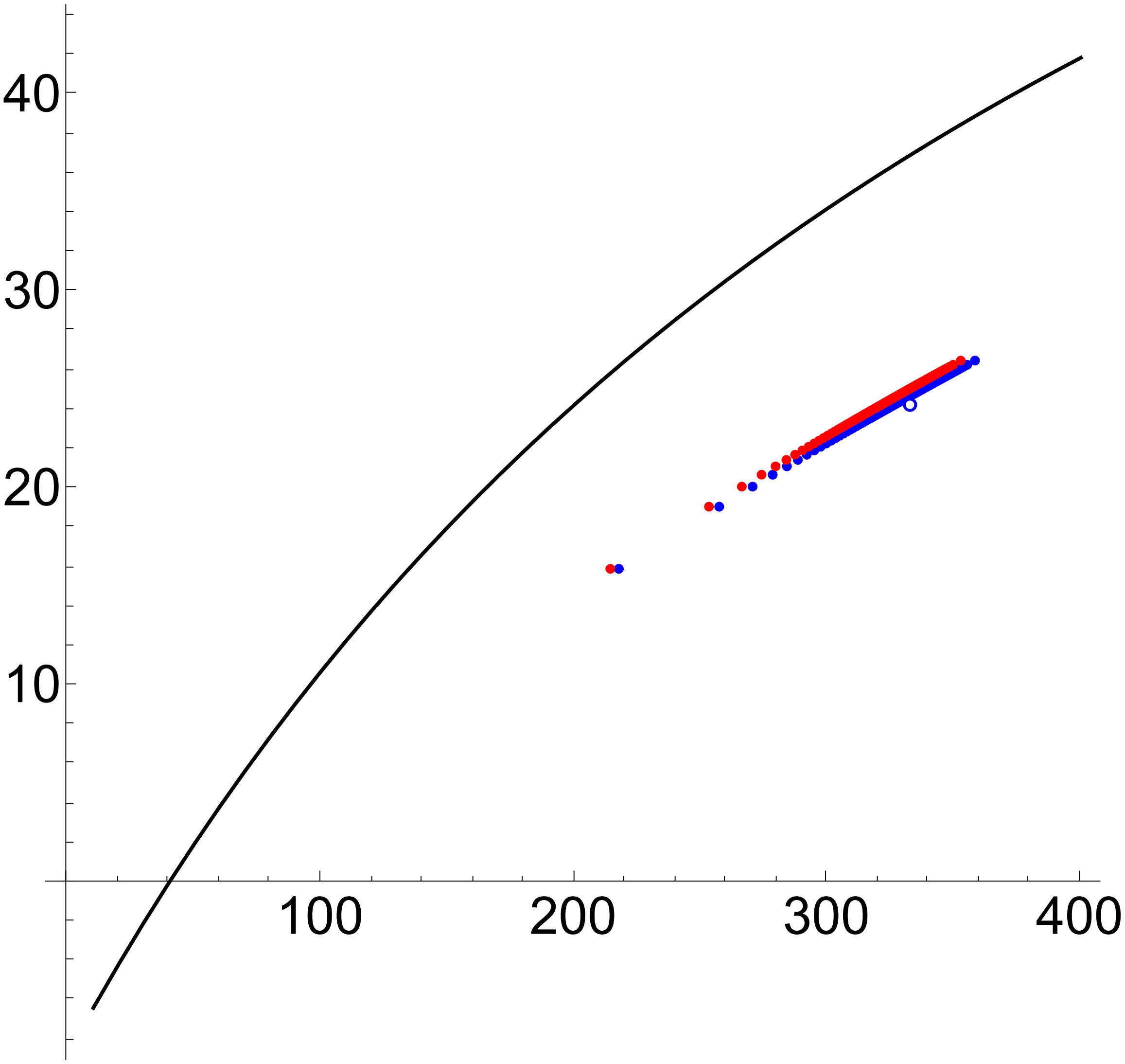


#### Build A Ociu curve from all solutions

*In[•]:=*

```
sol〚1〛;
```

*In[•]:=*

```
AllOcui = Table[0, Length[calist]];

AllAkGT = Table[0, Length[calist]];
```

In[•]:=

```
Do[ca = calist〚j〛;
  Aksol = Ak /. sol〚j〛 /. cu → calist〚j〛;
  fcsol = fc /. sol〚j〛 /. cu → calist〚j〛;
  ciUk = fcsol /. z → 0 /. cu → calist〚j〛;
  ciLk = fcsol /. z → L /. cu → calist〚j〛;
  clow = cl /. sol〚j〛 /. cu → calist〚j〛;
  AkGT = Total[Aksol] / Anum;
  Ocui = cu - 1.6 AkGT / (gsu + gsl) (* Ohmic upper ci*) /. cu → calist〚j〛;
  AllOcui〚j〛 = Ocui;
  AllAkGT〚j〛 = AkGT;
  OAciu = Transpose[{AllOcui, AllAkGT}], {j, 1, Length[calist]}];
```

In[•]:=

```
OAciuP = ListPlot[OAciu, PlotStyle → Blue, Joined → True];
(* State 1 ref curve gasx cui *)
```

Black line is Farquhar model and areole scale true relation, Red is gas ex A/ci based on Ohmic ci_avg using Ogiasc, Blue is Ohmic A/ciu.

In[•]:=

```
Show[OAciuP, fmAccP, PlotRange → All]
```

Out[•]=

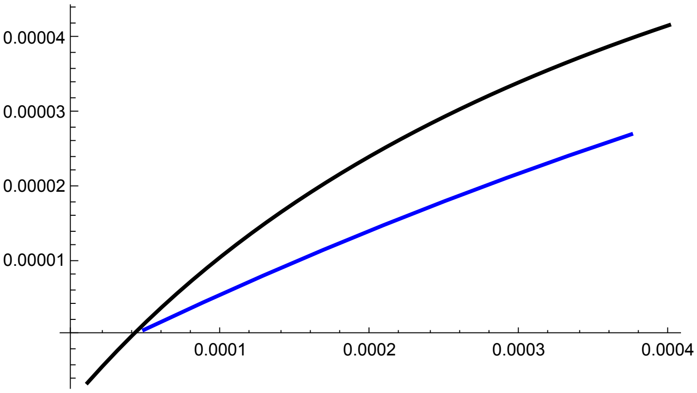


In[•]:=

```
Egs = gsu;
```

##### Accumulate Plots: avgciAciP and ciAciP are state 1 ref curves

*In[•]:=*

```
ToExpression["OAciuP" <> ToString[Evaluate[State]] <> " = OAciuP "];
(* Aciu curve from state of choice BLUE *)
ToExpression["fmAccP" <> ToString[Evaluate[State]] <> " = fmAccP "];
(* Aci curve Farquhar model for kth areole ci, BLACK *)
ToExpression["OcuiP" <> ToString[Evaluate[State]] <> " = OcuiP "];
(*Point data: A vs  Ohmic (gas ex) upper  ci, BLUE *)
ToExpression["McckMP" <> ToString[Evaluate[State]] <> " = McckMP "];
(*Point data: A vs true mean areole avg ci, GREEN *)
ToExpression["MccAvP" <> ToString[Evaluate[State]] <> " = MccAvP "];
(*Point data: A vs FM Av inverse ci, BLACK *)
ToExpression["p" <> ToString[Evaluate[State]] <> " = p "];
(* Upper pdf distribution gs *)
ToExpression["pd" <> ToString[Evaluate[State]] <> " = pd "];
(* Lower pdf distribution gs *)
ToExpression["pu" <> ToString[Evaluate[State]] <> " = pu "];
(* Upper areole distribution gs *)
ToExpression["pl" <> ToString[Evaluate[State]] <> " = pl "];
(* Lower areole distribution gs *)
ToExpression["pT" <> ToString[Evaluate[State]] <> " = pT "];
(* Total areole distribution added in parallel gs
 for water loss CO2 gain  and not for inert gas transit *)
```

##### Accumulate Data

*In[•]:=*

```
ToExpression["gmd" <> ToString[Evaluate[State]] <> " = gmd "];
ToExpression["ɣtd" <> ToString[Evaluate[State]] <> " = ɣtd "];
ToExpression["AkGT" <> ToString[Evaluate[State]] <> " = AkGT "];
ToExpression["Egs" <> ToString[Evaluate[State]] <> " = Egs "];
ToExpression["LFA" <> ToString[Evaluate[State]] <> " = LFA "];
ToExpression["LFAErr" <> ToString[Evaluate[State]] <> " = LFAErr "];
ToExpression["ciUErr" <> ToString[Evaluate[State]] <> " = ciUErr "];
ToExpression["gsuErr" <> ToString[Evaluate[State]] <> " = gsuErr "];
ToExpression["NRMSEU" <> ToString[Evaluate[State]] <> " = NRMSEU "];
ToExpression["RMSEU" <> ToString[Evaluate[State]] <> " = RMSEU "];
ToExpression["OgmErr" <> ToString[Evaluate[State]] <> " = OgmErr "];
ToExpression["MgmkErr" <> ToString[Evaluate[State]] <> " = MgmkErr "];
ToExpression["MgiasckErr" <> ToString[Evaluate[State]] <> " = MgiasckErr"];
```

### 3. Create bimodal distribution of stomatal

### conductances as function of instances on y axis

#### Specify upper and lower gs distributions (normalized to leaf area), alignment (1,0), and # of areoles for discretization (Anum)

*In[•]:=*

```
State = 3;
align = alignlist〚State〛;
(* set alighment to 1 for upper low matched to lower low gs,
or 0 for upper low matched to lower high gs *)
(* number of areoles *)
```

*In[•]:=*

```
ToExpression["γu=" <> "Dsu" <> ToString[Evaluate[State]]]
```

*Out[•]=*

$$1.32981\, e^{-22.2222\,(-0.7+x)^2} + 1.32981\, e^{-22.2222\,(-0.4+x)^2}$$

*In[•]:=*

```
ToExpression["γl=" <> "Dsl" <> ToString[Evaluate[State]]]
```

*Out[•]=*

0.01

#### Find normalization condition: Laisk eq 4 such that y axis is proportion of all stomata/leaf area characterized by that conductance value given by the x axis

*In[•]:=*

$$\text{norm} = \text{Re}\left[\int_0^\infty \gamma u \, dx\right]$$

*Out[•]=*

0.998084

*In[•]:=*

```
γun = γu / norm
```

*Out[•]=*

$$1.00192 \left(1.32981\, e^{-22.2222\,(-0.7+x)^2} + 1.32981\, e^{-22.2222\,(-0.4+x)^2}\right)$$

*In[•]:=*

$$\text{Re}\left[\int_0^\infty \gamma un \, dx\right]$$

*Out[•]=*

1.

*In[●]:=*

```
p = Plot[γun, {x, 0, xrange}, PlotRange → All, PlotStyle → {clist〚State〛, Thick}]
```

*Out[●]=*

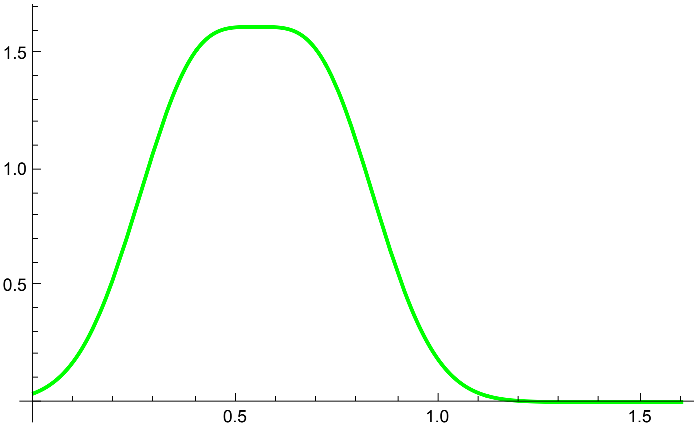


#### What is the mean values of this distribution of conductances?

*In[●]:=*

$$\text{gsu} = \text{Re}\left[\int_0^\infty \gamma\text{un}\; x \, dx\right]$$

*Out[●]=*

```
0.551145
```

#### Try to discretize gs; first find the bounding gs values from low to high that describe equal fractions of leaf area

*In[●]:=*

```
Clear[y]
```

*In[●]:=*

```
gint = Table[0, Anum];
```

*In[●]:=*

```
areole = Table[0, Anum];
```

*In[●]:=*

$$\text{Do}\Big[\text{sol} = \text{NSolve}\left[\int_0^y \gamma\text{un} \, dx == i / \text{Anum}, y, \text{Reals}\right];$$

```
 areole〚i〛 = i / Anum - (i - 1) / Anum;
 y = y /. sol;
 gint〚i〛 = y〚1〛;
 Clear[y], {i, 1, Anum - 1}]
```

*In[●]:=*

$$\text{SolL} = \text{NSolve}\left[\int_0^y \gamma\text{un} \, dx == .99999, y, \text{Reals}\right]$$

*Out[●]=*

```
{{y → 1.31619}}
```

*In[●]:=*

```
yL = y /. SolL
```

*Out[●]=*

```
{1.31619}
```

```
In[•]:= gint〚Anum〛 = yL〚1〛
Out[•]=
        1.31619
```

##### Find the average value of gs for each of these intervals and add cuticular conductance in parallel

```
In[•]:= gdisc = Table[0, Length[gint]];
```

*In[•]:=* $$\text{gdisc}[\![1]\!] = \text{ctk} + \text{Re}\left[\int_{0}^{\text{gint}[\![1]\!]} \gamma\text{un}\; x \, dx\right]$$

```
Out[•]=
        0.000642919
```

*In[•]:=* $$\text{Do}\left[\text{gdisc}[\![i]\!] = \text{ctk} + \text{Re}\left[\int_{\text{gint}[\![i-1]\!]}^{\text{gint}[\![i]\!]} \gamma\text{un}\; x \, dx\right], \{i, 2, \text{Anum}\}\right]$$

##### gdisc are the average conductances for each equal area patch of areole (1/L): sum them up to find the global average (equal weights add to 1)

*In[•]:=* $$\sum_{i=1}^{\text{Anum}} \text{gdisc}[\![i]\!]$$

```
Out[•]=
        0.551131
```

---

#### Lower surface

##### Try to discretize gs; first find the bounding gs values from low to high that describe equal fractions of leaf area

```
In[•]:= AvkMcc = 10^6 Av /. cc → cckM /. cu → calist〚8〛; (* areole scale Farquhar model *)
```

##### Find totals at leaf level for different representations of total A

```
In[•]:= 10^6 Total[Aksol] / Anum (* Areole  solutions for Ak *)
Out[•]=
        23.7149

In[•]:= 10^6 Total[Aktot] (* Sum upper and lower CO2 fluxes for each areole *)
Out[•]=
        23.7149

In[•]:= Total[AvkMcc] / Anum
         (* Areole scale Farquahr model mean, should be exactly Aktot *)
Out[•]=
        23.7149

In[•]:= 10^6 Av /. cc → Total[cckM] / Anum
           (* Farquhar model inverted at leaf scale based on average areole mean ci *)
Out[•]=
        23.7944
```

##### Check upper and lower individual areole fluxes of CO2:

*In[●]:=*

```
AUksol = Table[0, Anum];
ALksol = Table[0, Anum];
Do[AUksol〚i〛 = gdisc〚i〛/1.6 (cu - ciUk〚i〛) /. cu → calist〚8〛, {i, 1, Anum}];
Do[ALksol〚i〛 = gdiscl〚i〛/1.6 (clow - ciLk〚i〛), {i, 1, Anum}];
AUksol 10^6 Anum;
ALksol 10^6 Anum;
(AUksol + ALksol) 10^6 Anum;
Total[ALksol] (* Expected value zero *)
```

*Out[●]=*

```
0.
```

*In[●]:=*

---

### Find Ohmic Equivalent terms as observed by gas exchange (assuming here than ct, ctk=0 so all fluxes over upper surface only.)

*In[●]:=*

```
AkGT = Total[Aktot];
(* Gas ex measures total CO2 flux into leaf: for some experiments lower
   is net zero aso thia represents total CO2 into upper surface *)
```

##### Ohmic model ci,u based on observed upper surface gx (AkGT, gsu)

*In[●]:=*

```
Ocui = cu - 1.6 AkGT / gsu /. cu → calist〚8〛
```

*Out[●]=*

```
0.000331153
```

#### Areole (true) ci measures and aggregates (mean across areoles ))

*In[●]:=*

```
ciukM = Total[ciUk] / Anum;
```

*In[●]:=*

```
cilkM = Total[ciLk] / Anum;
```

*In[●]:=*

```
McckM = Total[cckM] / Anum ;(* mean of cc's across areoles *)
```

*In[●]:=*

```
McikM = Total[cikM] / Anum; (* mean of average ci's across areoles *)
```

*In[●]:=*

```
dcikM = Total[dcik] / Anum; (* average dci across all areoles *)
```

```
In[•]:= Mgmk = AkGT / (McikM - McckM)
Out[•]=
        0.2

In[•]:= Mgiasck = AkGT / (3 (ciukM - McikM))
Out[•]=
        1.57031

In[•]:= MgmkErr = (gm - Mgmk) / gm;
        MgiasckErr = (giasc - Mgiasck) / giasc;
```

#### Inverse modeling of Ohmic avg ci, ciu, cc from true FM fed A averaged across leaf surface and true gm, giasc compared to areole mean quantities:<br>Expected to hold for all sims (Check) as products of areole specific properties with constants (gm, giasc) should be well-behaved.

```
In[•]:= MccAv = cc /. FindRoot[AkGT == Av, {cc, McckM}]
Out[•]=
        0.000195369

In[•]:= MciAv = MccAv + AkGT / gm
Out[•]=
        0.000313943

In[•]:= MciAVErr = 100 (McikM - MciAv) / McikM
Out[•]=
        0.217342

In[•]:= MciuAv = MciAv + AkGT / (3 giasc)
Out[•]=
        0.000318977

In[•]:= MciuAvErr = 100 (ciukM - MciuAv) / ciukM
Out[•]=
        0.213919
```

#### Ohmic gm inference based on current observed gias,c AkGT and inverted FM to get Ohmic cc (MccAv)

```
In[•]:= Ogm = AkGT / (Ocui - MccAv)
Out[•]=
        0.174651
```

##### Ohmic errors relative to true areole means: This comparison is valid if areole means behave well above

*In[•]:=*

```
ciUErr = 100 (ciukM - Ocui) / ciukM
   (* Percent error of upper ci calculated gas ex vs true areole mean value *)
```

*Out[•]=*

```
-3.595
```

*In[•]:=*

```
gsuErr = 100 (gsu - (1.6 AkGT / (cu - MciuAv))) / gsu /.
  cu → calist〚8〛 (* Percent error in gsu relative to value
    that gives correct Fm expected value in OHmic calculation. *)
```

*Out[•]=*

```
15.0274
```

*In[•]:=*

```
OgmErr = 100 (gm - Ogm) / gm
```

*Out[•]=*

```
12.6743
```

#### Plot A/ci results

*In[•]:=*

```
fmcc = 10^-6 Table[10 i, {i, 1, 40}];
```

*In[•]:=*

```
fmA = Av /. cc → fmcc;
```

*In[•]:=*

```
fmAcc = Transpose[{fmcc, fmA}];
fmAccP = ListPlot[fmAcc, PlotStyle → Black, Joined → True];
(* True Farquhar model A/ci relation at areole scale *)
```

*In[•]:=*

```
OcuiP = ListPlot[{{Ocui, AkGT}}, PlotStyle → Blue]; (* gas x cui *)
```

*In[•]:=*

```
McckMP = ListPlot[{{McckM, AkGT}}, PlotStyle → Green];
(* Measured A vs actual mean areole average ci*)
```

*In[•]:=*

```
MccAvP = ListPlot[{{MccAv, AkGT}}, PlotStyle → Black];
(* Measured A vs FM Av inverse cc*)
```

In[•]:=

```
Show[McckMP, MccAvP] (*Black dot should cover green dot*)
```

Out[•]=

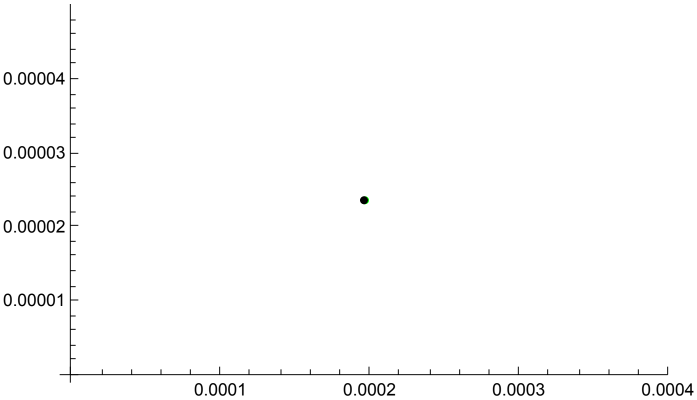


In[•]:=

```
Show[fmAccP, OcuiP, MccAvP] (* Black is Fm cc, Blue dot is GX value ciu *)
```

Out[•]=

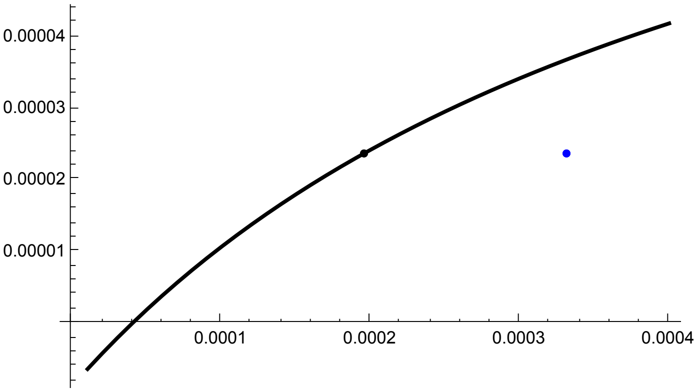


#### Scaled A/ci curves at areole scale: ‘acik’ is areole avg ci and A from solution so should follow FM; aciUk is ciU vs sum of upper and lower fluxes (should be equal to Aksol).

In[•]:=

```
Acik = Transpose[{10^6 cikM, 10^6 Aksol}];
AciUk = Transpose[{10^6 ciUk, 10^6 Anum Aktot}];
AUciUk = Transpose[{10^6 ciUk, 10^6 Anum AUksol}];
```

In[•]:=

```
AcikP = ListPlot[Acik, PlotStyle → {Red, Thick}];
```

In[•]:=

```
AciUkP = ListPlot[AciUk, PlotStyle → {Blue, Thick}];
```

In[•]:=

```
AUciUkP = ListPlot[AUciUk, PlotStyle → {Magenta, Thick}];
```

In[•]:=

```
scfmAci = Transpose[{10^6 fmcc, 10^6 fmA}];
scfmAciP = ListPlot[scfmAci, PlotStyle → {Black, Thick}, Joined → True];
(* True Farquhar model A/ci relation at areole scale *)
```

In[•]:=

```
scOcuiP = ListPlot[{{10^6 Ocui, 10^6 AkGT}},
   PlotStyle → Blue, PlotMarkers → "OpenMarkers"]; (* gas x cui *)
```

*In[•]:=*

```
Show[scfmAciP, AUciUkP, AciUkP, AcikP, scOcuiP, PlotRange → All, AxesOrigin → {0, 0},
 AxesStyle → Directive[Black, 28], ImageSize → 600, AspectRatio → 1]
```

*Out[•]=*

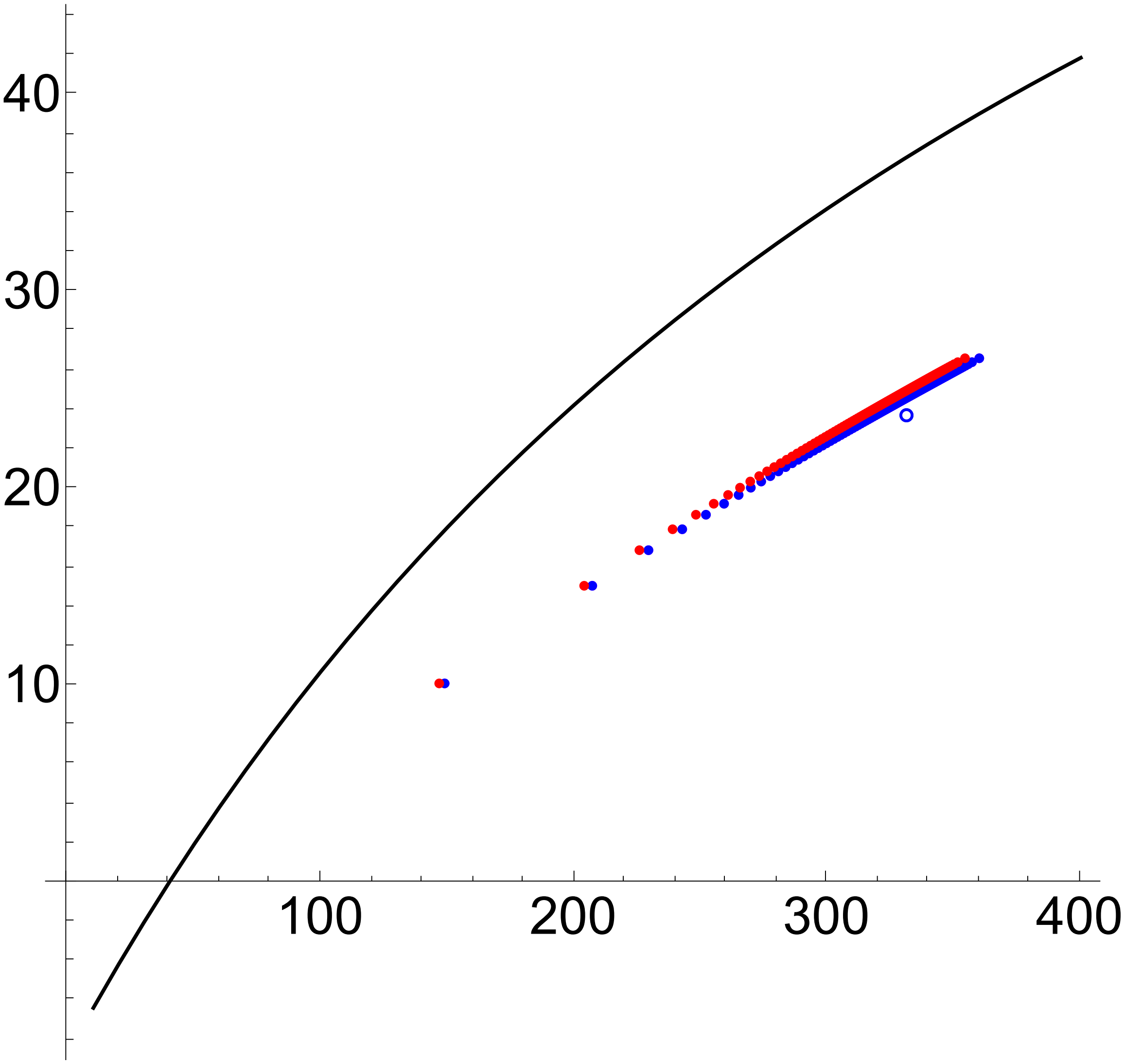


#### Build A Ociu curve from all solutions

*In[•]:=*

```
sol〚1〛;
```

*In[•]:=*

```
AllOcui = Table[0, Length[calist]];

AllAkGT = Table[0, Length[calist]];
```

*In[•]:=*

```
Do[ca = calist〚j〛;
  Aksol = Ak /. sol〚j〛 /. cu → calist〚j〛;
  fcsol = fc /. sol〚j〛 /. cu → calist〚j〛;
  ciUk = fcsol /. z → 0 /. cu → calist〚j〛;
  ciLk = fcsol /. z → L /. cu → calist〚j〛;
  clow = cl /. sol〚j〛 /. cu → calist〚j〛;
  AkGT = Total[Aksol] / Anum;
  Ocui = cu - 1.6 AkGT / (gsu + gsl) (* Ohmic upper ci*) /. cu → calist〚j〛;
  AllOcui〚j〛 = Ocui;
  AllAkGT〚j〛 = AkGT;
  OAciu = Transpose[{AllOcui, AllAkGT}], {j, 1, Length[calist]}];
```

*In[•]:=*

```
OAciuP = ListPlot[OAciu, PlotStyle → Blue, Joined → True];
(* State 1 ref curve gasx cui *)
```

Black line is Farquhar model and areole scale true relation, Red is gas ex A/ci based on Ohmic ci_avg using Ogiasc, Blue is Ohmic A/ciu.

*In[•]:=*

```
Show[OAciuP, fmAccP, PlotRange → All]
```

*Out[•]=*

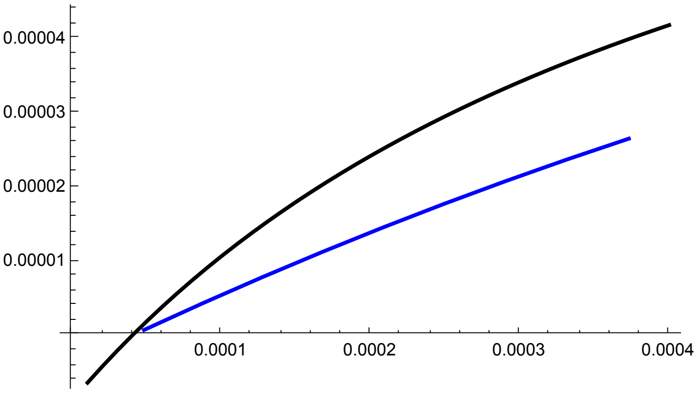


*In[•]:=*

```
Egs = gsu;
```

##### Accumulate Plots: avgciAciP and ciAciP are state 1 ref curves

*In[•]:=*

```
ToExpression["OAciuP" <> ToString[Evaluate[State]] <> " = OAciuP "];
(* Aciu curve from state of choice BLUE *)
ToExpression["fmAccP" <> ToString[Evaluate[State]] <> " = fmAccP "];
(* Aci curve Farquhar model for kth areole ci, BLACK *)
ToExpression["OcuiP" <> ToString[Evaluate[State]] <> " = OcuiP "];
(*Point data: A vs  Ohmic (gas ex) upper  ci, BLUE *)
ToExpression["McckMP" <> ToString[Evaluate[State]] <> " = McckMP "];
(*Point data: A vs true mean areole avg ci, GREEN *)
ToExpression["MccAvP" <> ToString[Evaluate[State]] <> " = MccAvP "];
(*Point data: A vs FM Av inverse ci, BLACK *)
ToExpression["p" <> ToString[Evaluate[State]] <> " = p "];
(* Upper pdf distribution gs *)
ToExpression["pd" <> ToString[Evaluate[State]] <> " = pd "];
(* Lower pdf distribution gs *)
ToExpression["pu" <> ToString[Evaluate[State]] <> " = pu "];
(* Upper areole distribution gs *)
ToExpression["pl" <> ToString[Evaluate[State]] <> " = pl "];
(* Lower areole distribution gs *)
ToExpression["pT" <> ToString[Evaluate[State]] <> " = pT "];
(* Total areole distribution added in parallel gs
 for water loss CO2 gain  and not for inert gas transit *)
```

##### Accumulate Data

*In[•]:=*

```
ToExpression["gmd" <> ToString[Evaluate[State]] <> " = gmd "];
ToExpression["ɣtd" <> ToString[Evaluate[State]] <> " = ɣtd "];
ToExpression["AkGT" <> ToString[Evaluate[State]] <> " = AkGT "];
ToExpression["Egs" <> ToString[Evaluate[State]] <> " = Egs "];
ToExpression["LFA" <> ToString[Evaluate[State]] <> " = LFA "];
ToExpression["LFAErr" <> ToString[Evaluate[State]] <> " = LFAErr "];
ToExpression["ciUErr" <> ToString[Evaluate[State]] <> " = ciUErr "];
ToExpression["gsuErr" <> ToString[Evaluate[State]] <> " = gsuErr "];
ToExpression["NRMSEU" <> ToString[Evaluate[State]] <> " = NRMSEU "];
ToExpression["RMSEU" <> ToString[Evaluate[State]] <> " = RMSEU "];
ToExpression["OgmErr" <> ToString[Evaluate[State]] <> " = OgmErr "];
ToExpression["MgmkErr" <> ToString[Evaluate[State]] <> " = MgmkErr "];
ToExpression["MgiasckErr" <> ToString[Evaluate[State]] <> " = MgiasckErr"];
```

### 4. Create bimodal distribution of stomatal

### conductances as function of instances on y axis

#### Specify upper and lower gs distributions (normalized to leaf area), alignment (1,0), and # of areoles for discretization (Anum)

*In[•]:=*

```
State = 4;
align = alignlist〚State〛;
(* set alighment to 1 for upper low matched to lower low gs,
or 0 for upper low matched to lower high gs *)
(* number of areoles *)
```

*In[•]:=*

```
ToExpression["γu=" <> "Dsu" <> ToString[Evaluate[State]]]
```

*Out[•]=*

$$1.32981\, e^{-22.2222\,(-0.75+x)^2} + 1.99471\, e^{-50.\,(-0.3+x)^2}$$

*In[•]:=*

```
ToExpression["γl=" <> "Dsl" <> ToString[Evaluate[State]]]
```

*Out[•]=*

0.01

#### Find normalization condition: Laisk eq 4 such that y axis is proportion of all stomata/leaf area characterized by that conductance value given by the x axis

*In[•]:=*

$$\text{norm} = \text{Re}\left[\int_0^{\infty} \gamma u \, dx\right]$$

*Out[•]=*

0.999325

*In[•]:=*

```
γun = γu / norm
```

*Out[•]=*

$$1.00068 \left(1.32981\, e^{-22.2222\,(-0.75+x)^2} + 1.99471\, e^{-50.\,(-0.3+x)^2}\right)$$

*In[•]:=*

$$\text{Re}\left[\int_0^{\infty} \gamma un \, dx\right]$$

*Out[•]=*

1.

*In[•]:=*

```
p = Plot[γun, {x, 0, xrange}, PlotRange → All, PlotStyle → {clist〚State〛, Thick}]
```

*Out[•]=*

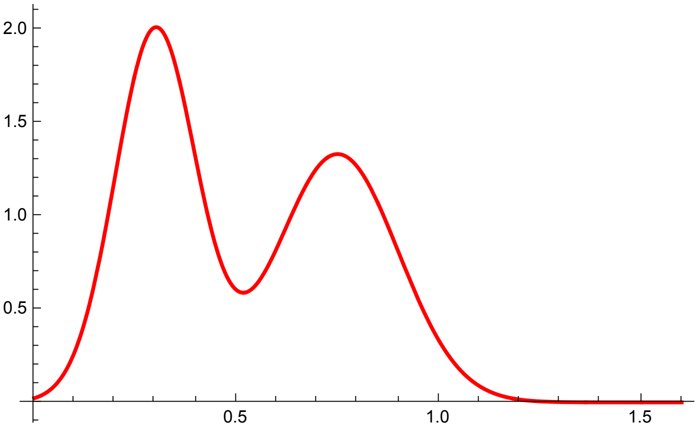


#### What is the mean values of this distribution of conductances?

*In[•]:=*

$$\text{gsu} = \text{Re}\left[\int_0^\infty \gamma\text{un}\, x \, dx\right]$$

*Out[•]=*

```
0.525374
```

#### Try to discretize gs; first find the bounding gs values from low to high that describe equal fractions of leaf area

*In[•]:=*

```
Clear[y]
```

*In[•]:=*

```
gint = Table[0, Anum];
```

*In[•]:=*

```
areole = Table[0, Anum];
```

*In[•]:=*

$$\text{Do}\Big[\text{sol} = \text{NSolve}\left[\int_0^y \gamma\text{un}\, dx == i / \text{Anum}, y, \text{Reals}\right];$$

```
 areole〚i〛 = i / Anum - (i - 1) / Anum;
 y = y /. sol;
 gint〚i〛 = y〚1〛;
 Clear[y], {i, 1, Anum - 1}]
```

*In[•]:=*

$$\text{SolL} = \text{NSolve}\left[\int_0^y \gamma\text{un}\, dx == .99999, y, \text{Reals}\right]$$

*Out[•]=*

```
{{y → 1.36615}}
```

*In[•]:=*

```
yL = y /. SolL
```

*Out[•]=*

```
{1.36615}
```

```
In[•]:= gint〚Anum〛 = yL〚1〛
Out[•]=
        1.36615
```

##### Find the average value of gs for each of these intervals and add cuticular conductance in parallel

```
In[•]:= gdisc = Table[0, Length[gint]];
```

In[•]:= $\text{gdisc}[[1]] = \text{ctk} + \text{Re}\left[\int_{0}^{\text{gint}[[1]]} \gamma\text{un}\; x \, dx\right]$

```
Out[•]=
        0.000662693
```

In[•]:= $\text{Do}\left[\text{gdisc}[[i]] = \text{ctk} + \text{Re}\left[\int_{\text{gint}[[i-1]]}^{\text{gint}[[i]]} \gamma\text{un}\; x \, dx\right], \{i, 2, \text{Anum}\}\right]$

##### gdisc are the average conductances for each equal area patch of areole (1/L): sum them up to find the global average (equal weights add to 1)

In[•]:= $\sum_{i=1}^{\text{Anum}} \text{gdisc}[[i]]$

```
Out[•]=
        0.52536
```

---

#### Lower surface

##### Try to discretize gs; first find the bounding gs values from low to high that describe equal fractions of leaf area

*In[•]:=*

$$\text{lowA} = - \frac{\phi \, \text{cD}}{1.6 \, \tau} \, \partial_z \, \text{fc} \; /. \; z \rightarrow L;$$

*In[•]:=*

$$\text{highA} = - \frac{\phi \, \text{cD}}{1.6 \, \tau} \, \partial_z \, \text{fc} \; /. \; z \rightarrow 0;$$

#### Find expressions for Farquhar model A for each areole Avk from avg ci expressions as functions of Ak and cl and start equation list with constraint all lower fluxes sum to zero

```
In[•]:= AvkMcc = 10^6 Av /. cc → cckM /. cu → calist〚8〛; (* areole scale Farquhar model *)
```

##### Find totals at leaf level for different representations of total A

```
In[•]:= 10^6 Total[Aksol] / Anum (* Areole  solutions for Ak *)
Out[•]=
        23.0963

In[•]:= 10^6 Total[Aktot] (* Sum upper and lower CO2 fluxes for each areole *)
Out[•]=
        23.0963

In[•]:= Total[AvkMcc] / Anum
         (* Areole scale Farquahr model mean, should be exactly Aktot *)
Out[•]=
        23.0963

In[•]:= 10^6 Av /. cc → Total[cckM] / Anum
           (* Farquhar model inverted at leaf scale based on average areole mean ci *)
Out[•]=
        23.2118
```

##### Check upper and lower individual areole fluxes of CO2:

*In[•]:=*

```
AUksol = Table[0, Anum];
ALksol = Table[0, Anum];
Do[AUksol〚i〛 = (gdisc〚i〛/1.6) (cu - ciUk〚i〛) /. cu → calist〚8〛, {i, 1, Anum}];
Do[ALksol〚i〛 = (gdiscl〚i〛/1.6) (clow - ciLk〚i〛), {i, 1, Anum}];
AUksol 10^6 Anum;
ALksol 10^6 Anum;
(AUksol + ALksol) 10^6 Anum;
Total[ALksol] (* Expected value zero *)
```

*Out[•]=*

```
0.
```

*In[•]:=*

---

### Find Ohmic Equivalent terms as observed by gas exchange (assuming here than ct, ctk=0 so all fluxes over upper surface only.)

*In[•]:=*

```
AkGT = Total[Aktot];
(* Gas ex measures total CO2 flux into leaf: for some experiments lower
   is net zero aso thia represents total CO2 into upper surface *)
```

##### Ohmic model ci,u based on observed upper surface gx (AkGT, gsu)

*In[•]:=*

```
Ocui = cu - 1.6 AkGT / gsu /. cu → calist〚8〛
```

*Out[•]=*

```
0.000329659
```

#### Areole (true) ci measures and aggregates (mean across areoles ))

*In[•]:=*

```
ciukM = Total[ciUk] / Anum;
```

*In[•]:=*

```
cilkM = Total[ciLk] / Anum;
```

*In[•]:=*

```
McckM = Total[cckM] / Anum ;(* mean of cc's across areoles *)
```

*In[•]:=*

```
McikM = Total[cikM] / Anum; (* mean of average ci's across areoles *)
```

*In[•]:=*

```
dcikM = Total[dcik] / Anum; (* average dci across all areoles *)
```

```
In[•]:= Mgmk = AkGT / (McikM - McckM)
Out[•]=
        0.2

In[•]:= Mgiasck = AkGT / (3 (ciukM - McikM))
Out[•]=
        1.57031

In[•]:= MgmkErr = (gm - Mgmk) / gm;
        MgiasckErr = (giasc - Mgiasck) / giasc;
```

##### Inverse modeling of Ohmic avg ci, ciu, cc from true FM fed A averaged across leaf surface and true gm, giasc compared to areole mean quantities: Expected to hold for all sims (Check) as products of areole specific properties with constants (gm, giasc) should be well-behaved.

```
In[•]:= MccAv = cc /. FindRoot[AkGT == Av, {cc, McckM}]
Out[•]=
        0.000190099

In[•]:= MciAv = MccAv + AkGT / gm
Out[•]=
        0.00030558

In[•]:= MciAVErr = 100 (McikM - MciAv) / McikM
Out[•]=
        0.318759

In[•]:= MciuAv = MciAv + AkGT / (3 giasc)
Out[•]=
        0.000310483

In[•]:= MciuAvErr = 100 (ciukM - MciuAv) / ciukM
Out[•]=
        0.313741
```

##### Ohmic gm inference based on current observed gias,c AkGT and inverted FM to get Ohmic cc (MccAv)

```
In[•]:= Ogm = AkGT / (Ocui - MccAv)
Out[•]=
        0.165493
```

##### Ohmic errors relative to true areole means: This comparison is valid if areole means behave well above

*In[•]:=*

```
ciUErr = 100 (ciukM - Ocui) / ciukM
   (* Percent error of upper ci calculated gas ex vs true areole mean value *)
```

*Out[•]=*

```
-5.84325
```

*In[•]:=*

```
gsuErr = 100 (gsu - (1.6 AkGT / (cu - MciuAv))) / gsu /.
  cu → calist〚8〛 (* Percent error in gsu relative to value
    that gives correct Fm expected value in OHmic calculation. *)
```

*Out[•]=*

```
21.4222
```

*In[•]:=*

```
OgmErr = 100 (gm - Ogm) / gm
```

*Out[•]=*

```
17.2536
```

#### Plot A/ci results

*In[•]:=*

```
fmcc = 10^-6 Table[10 i, {i, 1, 40}];
```

*In[•]:=*

```
fmA = Av /. cc → fmcc;
```

*In[•]:=*

```
fmAcc = Transpose[{fmcc, fmA}];
fmAccP = ListPlot[fmAcc, PlotStyle → Black, Joined → True];
(* True Farquhar model A/ci relation at areole scale *)
```

*In[•]:=*

```
OcuiP = ListPlot[{{Ocui, AkGT}}, PlotStyle → Blue]; (* gas x cui *)
```

*In[•]:=*

```
McckMP = ListPlot[{{McckM, AkGT}}, PlotStyle → Green];
(* Measured A vs actual mean areole average ci*)
```

*In[•]:=*

```
MccAvP = ListPlot[{{MccAv, AkGT}}, PlotStyle → Black];
(* Measured A vs FM Av inverse cc*)
```

*In[•]:=*

```
Show[McckMP, MccAvP] (*Black dot should cover green dot*)
```

*Out[•]=*

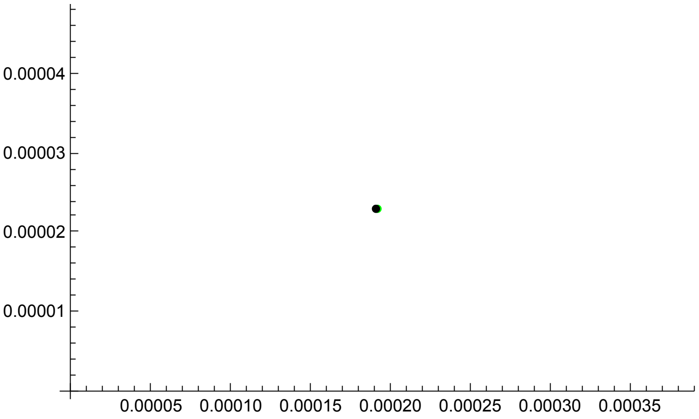


*In[•]:=*

```
Show[fmAccP, OcuiP, MccAvP] (* Black is Fm cc, Blue dot is GX value ciu *)
```

*Out[•]=*

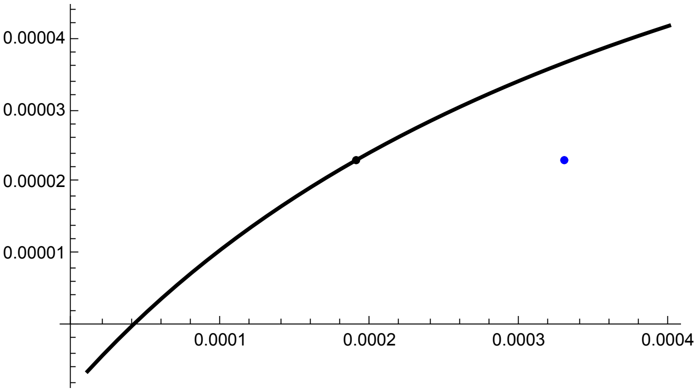


#### Scaled A/ci curves at areole scale: ‘acik’ is areole avg ci and A from solution so should follow FM; aciUk is ciU vs sum of upper and lower fluxes (should be equal to Aksol).

*In[•]:=*

```
Acik = Transpose[{10^6 cikM, 10^6 Aksol}];
AciUk = Transpose[{10^6 ciUk, 10^6 Anum Aktot}];
AUciUk = Transpose[{10^6 ciUk, 10^6 Anum AUksol}];
```

*In[•]:=*

```
AcikP = ListPlot[Acik, PlotStyle → {Red, Thick}];
```

*In[•]:=*

```
AciUkP = ListPlot[AciUk, PlotStyle → {Blue, Thick}];
```

*In[•]:=*

```
AUciUkP = ListPlot[AUciUk, PlotStyle → {Magenta, Thick}];
```

*In[•]:=*

```
scfmAci = Transpose[{10^6 fmcc, 10^6 fmA}];
scfmAciP = ListPlot[scfmAci, PlotStyle → {Black, Thick}, Joined → True];
(* True Farquhar model A/ci relation at areole scale *)
```

*In[•]:=*

```
scOcuiP = ListPlot[{{10^6 Ocui, 10^6 AkGT}},
   PlotStyle → Blue, PlotMarkers → "OpenMarkers"]; (* gas x cui *)
```

*In[•]:=*

```
Show[scfmAciP, AUciUkP, AciUkP, AcikP, scOcuiP, PlotRange → All, AxesOrigin → {0, 0},
 AxesStyle → Directive[Black, 28], ImageSize → 600, AspectRatio → 1]
```

*Out[•]=*

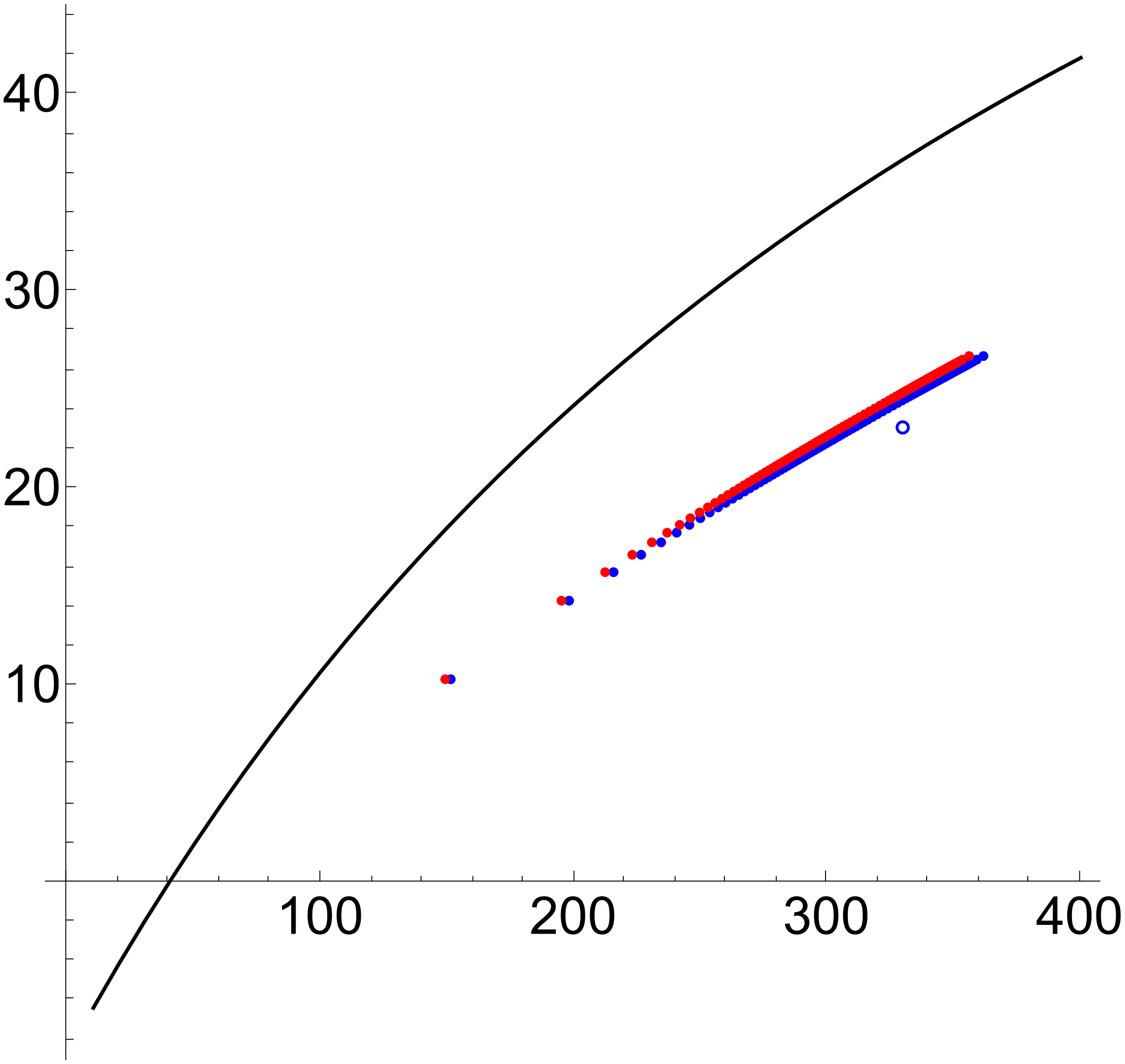


#### Build A Ociu curve from all solutions

*In[•]:=*

```
sol〚1〛;
```

*In[•]:=*

```
AllOcui = Table[0, Length[calist]];

AllAkGT = Table[0, Length[calist]];
```

In[•]:=

```
Do[ca = calist〚j〛;
  Aksol = Ak /. sol〚j〛 /. cu → calist〚j〛;
  fcsol = fc /. sol〚j〛 /. cu → calist〚j〛;
  ciUk = fcsol /. z → 0 /. cu → calist〚j〛;
  ciLk = fcsol /. z → L /. cu → calist〚j〛;
  clow = cl /. sol〚j〛 /. cu → calist〚j〛;
  AkGT = Total[Aksol] / Anum;
  Ocui = cu - 1.6 AkGT / (gsu + gsl) (* Ohmic upper ci*) /. cu → calist〚j〛;
  AllOcui〚j〛 = Ocui;
  AllAkGT〚j〛 = AkGT;
  OAciu = Transpose[{AllOcui, AllAkGT}], {j, 1, Length[calist]}];
```

In[•]:=

```
OAciuP = ListPlot[OAciu, PlotStyle → Blue, Joined → True];
(* State 1 ref curve gasx cui *)
```

Black line is Farquhar model and areole scale true relation, Red is gas ex A/ci based on Ohmic ci_avg using Ogiasc, Blue is Ohmic A/ciu.

In[•]:=

```
Show[OAciuP, fmAccP, PlotRange → All]
```

Out[•]=

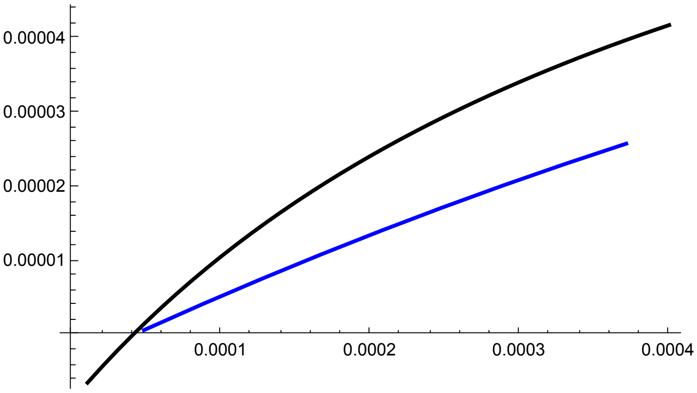


In[•]:=

```
Egs = gsu;
```

##### Accumulate Plots: avgciAciP and ciAciP are state 1 ref curves

*In[•]:=*

```
ToExpression["OAciuP" <> ToString[Evaluate[State]] <> " = OAciuP "];
(* Aciu curve from state of choice BLUE *)
ToExpression["fmAccP" <> ToString[Evaluate[State]] <> " = fmAccP "];
(* Aci curve Farquhar model for kth areole ci, BLACK *)
ToExpression["OcuiP" <> ToString[Evaluate[State]] <> " = OcuiP "];
(*Point data: A vs  Ohmic (gas ex) upper  ci, BLUE *)
ToExpression["McckMP" <> ToString[Evaluate[State]] <> " = McckMP "];
(*Point data: A vs true mean areole avg ci, GREEN *)
ToExpression["MccAvP" <> ToString[Evaluate[State]] <> " = MccAvP "];
(*Point data: A vs FM Av inverse ci, BLACK *)
ToExpression["p" <> ToString[Evaluate[State]] <> " = p "];
(* Upper pdf distribution gs *)
ToExpression["pd" <> ToString[Evaluate[State]] <> " = pd "];
(* Lower pdf distribution gs *)
ToExpression["pu" <> ToString[Evaluate[State]] <> " = pu "];
(* Upper areole distribution gs *)
ToExpression["pl" <> ToString[Evaluate[State]] <> " = pl "];
(* Lower areole distribution gs *)
ToExpression["pT" <> ToString[Evaluate[State]] <> " = pT "];
(* Total areole distribution added in parallel gs
 for water loss CO2 gain  and not for inert gas transit *)
```

##### Accumulate Data

*In[•]:=*

```
ToExpression["gmd" <> ToString[Evaluate[State]] <> " = gmd "];
ToExpression["ɤtd" <> ToString[Evaluate[State]] <> " = ɤtd "];
ToExpression["AkGT" <> ToString[Evaluate[State]] <> " = AkGT "];
ToExpression["Egs" <> ToString[Evaluate[State]] <> " = Egs "];
ToExpression["LFA" <> ToString[Evaluate[State]] <> " = LFA "];
ToExpression["LFAErr" <> ToString[Evaluate[State]] <> " = LFAErr "];
ToExpression["ciUErr" <> ToString[Evaluate[State]] <> " = ciUErr "];
ToExpression["gsuErr" <> ToString[Evaluate[State]] <> " = gsuErr "];
ToExpression["NRMSEU" <> ToString[Evaluate[State]] <> " = NRMSEU "];
ToExpression["RMSEU" <> ToString[Evaluate[State]] <> " = RMSEU "];
ToExpression["OgmErr" <> ToString[Evaluate[State]] <> " = OgmErr "];
ToExpression["MgmkErr" <> ToString[Evaluate[State]] <> " = MgmkErr "];
ToExpression["MgiasckErr" <> ToString[Evaluate[State]] <> " = MgiasckErr"];
```

### 5. Create bimodal distribution of stomatal

### conductances as function of instances on y axis

#### Specify upper and lower gs distributions (normalized to leaf area), alignment (1,0), and # of areoles for discretization (Anum)

*In[•]:=*

```
State = 5;
align = alignlist〚State〛;
(* set alighment to 1 for upper low matched to lower low gs,
or 0 for upper low matched to lower high gs *)
(* number of areoles *)
```

*In[•]:=*

```
ToExpression["γu=" <> "Dsu" <> ToString[Evaluate[State]]]
```

*Out[•]=*

$$1.32981\, e^{-22.2222\,(-0.8+x)^2} + 3.98942\, e^{-200.\,(-0.2+x)^2}$$

*In[•]:=*

```
ToExpression["γl=" <> "Dsl" <> ToString[Evaluate[State]]]
```

*Out[•]=*

0.01

#### Find normalization condition: Laisk eq 4 such that y axis is proportion of all stomata/leaf area characterized by that conductance value given by the x axis

*In[•]:=*

$$\text{norm} = \text{Re}\left[\int_0^\infty \gamma u \, dx\right]$$

*Out[•]=*

0.999984

*In[•]:=*

```
γun = γu / norm
```

*Out[•]=*

$$1.00002 \left(1.32981\, e^{-22.2222\,(-0.8+x)^2} + 3.98942\, e^{-200.\,(-0.2+x)^2}\right)$$

*In[•]:=*

$$\text{Re}\left[\int_0^\infty \gamma un \, dx\right]$$

*Out[•]=*

1.

*In[•]:=*

```
p = Plot[γun, {x, 0, xrange}, PlotRange → All, PlotStyle → {clist〚State〛, Thick}]
```

*Out[•]=*

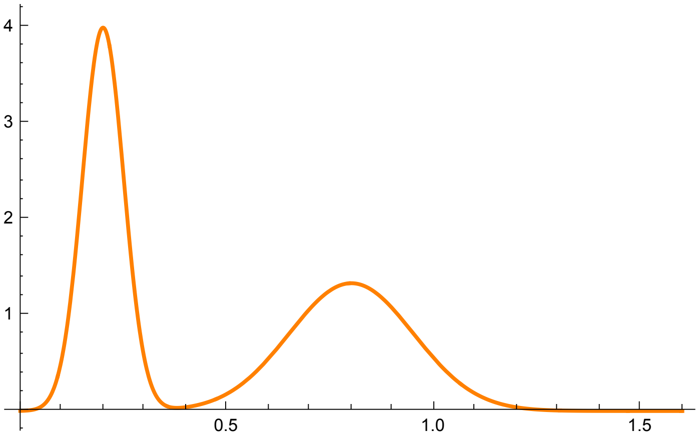


#### What is the mean values of this distribution of conductances?

*In[•]:=*

$$\text{gsu} = \text{Re}\left[\int_0^{\infty} \gamma\text{un}\; x \, dx\right]$$

*Out[•]=*

```
0.500008
```

#### Try to discretize gs; first find the bounding gs values from low to high that describe equal fractions of leaf area

*In[•]:=*

```
Clear[y]
```

*In[•]:=*

```
gint = Table[0, Anum];
```

*In[•]:=*

```
areole = Table[0, Anum];
```

*In[•]:=*

$$\text{Do}\Big[\text{sol} = \text{NSolve}\left[\int_0^{y} \gamma\text{un}\, dx == i / \text{Anum},\ y,\ \text{Reals}\right];$$

```
 areole〚i〛 = i / Anum - (i - 1) / Anum;
 y = y /. sol;
 gint〚i〛 = y〚1〛;
 Clear[y], {i, 1, Anum - 1}]
```

*In[•]:=*

$$\text{SolL} = \text{NSolve}\left[\int_0^{y} \gamma\text{un}\, dx == .99999,\ y,\ \text{Reals}\right]$$

*Out[•]=*

```
{{y → 1.41612}}
```

*In[•]:=*

```
yL = y /. SolL
```

*Out[•]=*

```
{1.41612}
```

*In[•]:=*

```
gint〚Anum〛 = yL〚1〛
```

*Out[•]=*

```
1.41612
```

##### Find the average value of gs for each of these intervals and add cuticular conductance in parallel

*In[•]:=*

```
gdisc = Table[0, Length[gint]];
```

*In[•]:=*

$$\text{gdisc}[\![1]\!] = \text{ctk} + \text{Re}\left[\int_{0}^{\text{gint}[\![1]\!]} \gamma\text{un}\ x\, dx\right]$$

*Out[•]=*

```
0.000791246
```

*In[•]:=*

$$\text{Do}\left[\text{gdisc}[\![i]\!] = \text{ctk} + \text{Re}\left[\int_{\text{gint}[\![i-1]\!]}^{\text{gint}[\![i]\!]} \gamma\text{un}\ x\, dx\right], \{i, 2, \text{Anum}\}\right]$$

##### gdisc are the average conductances for each equal area patch of areole (1/L): sum them up to find the global average (equal weights add to 1)

*In[•]:=*

$$\sum_{i=1}^{\text{Anum}} \text{gdisc}[\![i]\!]$$

*Out[•]=*

```
0.499994
```

---

#### Lower surface

##### Try to discretize gs; first find the bounding gs values from low to high that describe equal fractions of leaf area

*In[•]:=*

$$\text{lowA} = -\frac{\phi \, \text{cD}}{1.6 \, \tau} \, \partial_z \, \text{fc} \; /. \; z \rightarrow L;$$

*In[•]:=*

$$\text{highA} = -\frac{\phi \, \text{cD}}{1.6 \, \tau} \, \partial_z \, \text{fc} \; /. \; z \rightarrow 0;$$

##### Find expressions for Farquhar model A for each areole Avk from avg ci expressions as functions of Ak and cl and start equation list with constraint all lower fluxes sum to zero

```
In[•]:= AvkMcc = 10^6 Av /. cc → cckM /. cu → calist〚8〛; (* areole scale Farquhar model *)
```

##### Find totals at leaf level for different representations of total A

```
In[•]:= 10^6 Total[Aksol] / Anum (* Areole  solutions for Ak *)
Out[•]=
        21.9966

In[•]:= 10^6 Total[Aktot] (* Sum upper and lower CO2 fluxes for each areole *)
Out[•]=
        21.9966

In[•]:= Total[AvkMcc] / Anum
         (* Areole scale Farquahr model mean, should be exactly Aktot *)
Out[•]=
        21.9966

In[•]:= 10^6 Av /. cc → Total[cckM] / Anum
           (* Farquhar model inverted at leaf scale based on average areole mean ci *)
Out[•]=
        22.1969
```

##### Check upper and lower individual areole fluxes of CO2:

```
In[•]:= AUksol = Table[0, Anum];
        ALksol = Table[0, Anum];
        Do[AUksol〚i〛 = gdisc〚i〛/1.6 (cu - ciUk〚i〛) /. cu → calist〚8〛, {i, 1, Anum}];
        Do[ALksol〚i〛 = gdiscl〚i〛/1.6 (clow - ciLk〚i〛), {i, 1, Anum}];
        AUksol 10^6 Anum;
        ALksol 10^6 Anum;
        (AUksol + ALksol) 10^6 Anum;
        Total[ALksol] (* Expected value zero *)

Out[•]=
        0.

In[•]:=
```

---

### Find Ohmic Equivalent terms as observed by gas exchange (assuming here than ct, ctk=0 so all fluxes over upper surface only.)

```
In[•]:= AkGT = Total[Aktot];
        (* Gas ex measures total CO2 flux into leaf: for some experiments lower
           is net zero aso thia represents total CO2 into upper surface *)
```

##### Ohmic model ci,u based on observed upper surface gx (AkGT, gsu)

```
In[•]:= Ocui = cu - 1.6 AkGT / gsu /. cu → calist〚8〛

Out[•]=
        0.00032961
```

#### Areole (true) ci measures and aggregates (mean across areoles ))

```
In[•]:= ciukM = Total[ciUk] / Anum;

In[•]:= cilkM = Total[ciLk] / Anum;

In[•]:= McckM = Total[cckM] / Anum ;(* mean of cc's across areoles *)

In[•]:= McikM = Total[cikM] / Anum; (* mean of average ci's across areoles *)

In[•]:= dcikM = Total[dcik] / Anum; (* average dci across all areoles *)
```

```
In[•]:= Mgmk = AkGT / (McikM - McckM)
Out[•]=
        0.2

In[•]:= Mgiasck = AkGT / (3 (ciukM - McikM))
Out[•]=
        1.57031

In[•]:= MgmkErr = (gm - Mgmk) / gm;
        MgiasckErr = (giasc - Mgiasck) / giasc;
```

##### Inverse modeling of Ohmic avg ci, ciu, cc from true FM fed A averaged across leaf surface and true gm, giasc compared to areole mean quantities:<br>Expected to hold for all sims (Check) as products of areole specific properties with constants (gm, giasc) should be well-behaved.

```
In[•]:= MccAv = cc /. FindRoot[AkGT == Av, {cc, McckM}]
Out[•]=
        0.000180937

In[•]:= MciAv = MccAv + AkGT / gm
Out[•]=
        0.00029092

In[•]:= MciAVErr = 100 (McikM - MciAv) / McikM
Out[•]=
        0.563945

In[•]:= MciuAv = MciAv + AkGT / (3 giasc)
Out[•]=
        0.000295589

In[•]:= MciuAvErr = 100 (ciukM - MciuAv) / ciukM
Out[•]=
        0.555086
```

##### Ohmic gm inference based on current observed gias,c AkGT and inverted FM to get Ohmic cc (MccAv)

```
In[•]:= Ogm = AkGT / (Ocui - MccAv)
Out[•]=
        0.147952
```

##### Ohmic errors relative to true areole means: This comparison is valid if areole means behave well above

*In[•]:=*

```
ciUErr = 100 (ciukM - Ocui) / ciukM
    (* Percent error of upper ci calculated gas ex vs true areole mean value *)
```

*Out[•]=*

```
-10.8907
```

*In[•]:=*

```
gsuErr = 100 (gsu - (1.6 AkGT / (cu - MciuAv))) / gsu /.
  cu → calist〚8〛 (* Percent error in gsu relative to value
    that gives correct Fm expected value in OHmic calculation. *)
```

*Out[•]=*

```
32.5839
```

*In[•]:=*

```
OgmErr = 100 (gm - Ogm) / gm
```

*Out[•]=*

```
26.0238
```

#### Plot A/ci results

*In[•]:=*

```
fmcc = 10^-6 Table[10 i, {i, 1, 40}];
```

*In[•]:=*

```
fmA = Av /. cc → fmcc;
```

*In[•]:=*

```
fmAcc = Transpose[{fmcc, fmA}];
fmAccP = ListPlot[fmAcc, PlotStyle → Black, Joined → True];
(* True Farquhar model A/ci relation at areole scale *)
```

*In[•]:=*

```
OcuiP = ListPlot[{{Ocui, AkGT}}, PlotStyle → Blue]; (* gas x cui *)
```

*In[•]:=*

```
McckMP = ListPlot[{{McckM, AkGT}}, PlotStyle → Green];
(* Measured A vs actual mean areole average ci*)
```

*In[•]:=*

```
MccAvP = ListPlot[{{MccAv, AkGT}}, PlotStyle → Black];
(* Measured A vs FM Av inverse cc*)
```

*In[•]:=*

```
Show[McckMP, MccAvP] (*Black dot should cover green dot*)
```

*Out[•]=*

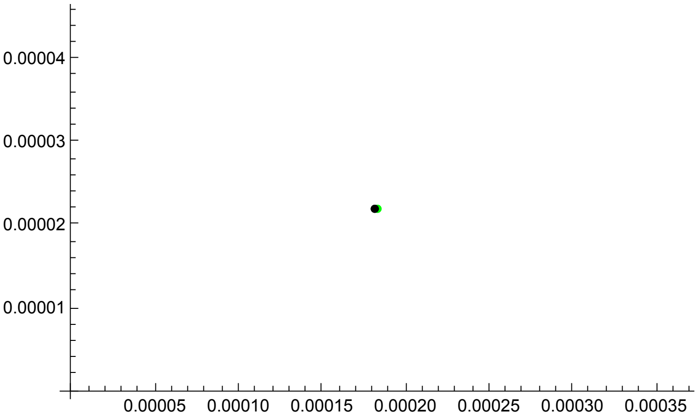


*In[•]:=*

```
Show[fmAccP, OcuiP, MccAvP] (* Black is Fm cc, Blue dot is GX value ciu *)
```

*Out[•]=*

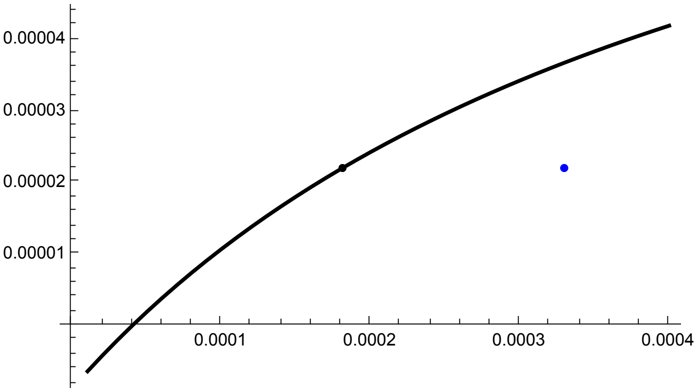


#### Scaled A/ci curves at areole scale: ‘acik’ is areole avg ci and A from solution so should follow FM; aciUk is ciU vs sum of upper and lower fluxes (should be equal to Aksol).

*In[•]:=*

```
Acik = Transpose[{10^6 cikM, 10^6 Aksol}];
AciUk = Transpose[{10^6 ciUk, 10^6 Anum Aktot}];
AUciUk = Transpose[{10^6 ciUk, 10^6 Anum AUksol}];
```

*In[•]:=*

```
AcikP = ListPlot[Acik, PlotStyle → {Red, Thick}];
```

*In[•]:=*

```
AciUkP = ListPlot[AciUk, PlotStyle → {Blue, Thick}];
```

*In[•]:=*

```
AUciUkP = ListPlot[AUciUk, PlotStyle → {Magenta, Thick}];
```

*In[•]:=*

```
scfmAci = Transpose[{10^6 fmcc, 10^6 fmA}];
scfmAciP = ListPlot[scfmAci, PlotStyle → {Black, Thick}, Joined → True];
(* True Farquhar model A/ci relation at areole scale *)
```

*In[•]:=*

```
scOcuiP = ListPlot[{{10^6 Ocui, 10^6 AkGT}},
    PlotStyle → Blue, PlotMarkers → "OpenMarkers"]; (* gas x cui *)
```

In[•]:=
```
Show[scfmAciP, AUciUkP, AciUkP, AcikP, scOcuiP, PlotRange → All, AxesOrigin → {0, 0},
 AxesStyle → Directive[Black, 28], ImageSize → 600, AspectRatio → 1]
```

Out[•]=

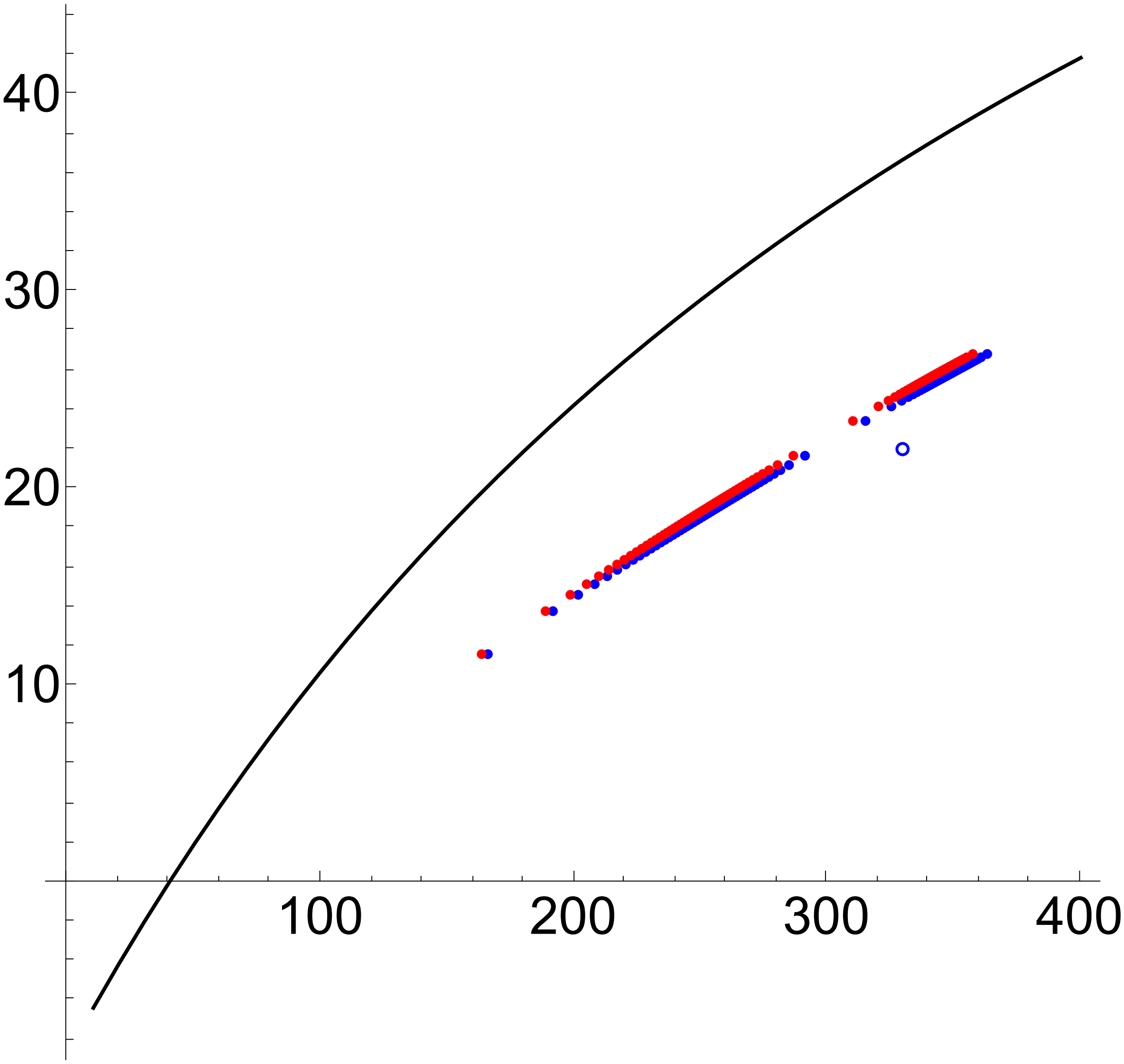


#### Build A Ociu curve from all solutions

In[•]:=
```
sol〚1〛;
```

In[•]:=
```
AllOcui = Table[0, Length[calist]];

AllAkGT = Table[0, Length[calist]];
```

In[•]:=

```
Do[ca = calist〚j〛;
  Aksol = Ak /. sol〚j〛 /. cu → calist〚j〛;
  fcsol = fc /. sol〚j〛 /. cu → calist〚j〛;
  ciUk = fcsol /. z → 0 /. cu → calist〚j〛;
  ciLk = fcsol /. z → L /. cu → calist〚j〛;
  clow = cl /. sol〚j〛 /. cu → calist〚j〛;
  AkGT = Total[Aksol] / Anum;
  Ocui = cu - 1.6 AkGT / (gsu + gsl) (* Ohmic upper ci*) /. cu → calist〚j〛;
  AllOcui〚j〛 = Ocui;
  AllAkGT〚j〛 = AkGT;
  OAciu = Transpose[{AllOcui, AllAkGT}], {j, 1, Length[calist]}];
```

In[•]:=

```
OAciuP = ListPlot[OAciu, PlotStyle → Blue, Joined → True];
(* State 1 ref curve gasx cui *)
```

Black line is Farquhar model and areole scale true relation, Red is gas ex A/ci based on Ohmic ci_avg using Ogiasc, Blue is Ohmic A/ciu.

In[•]:=

```
Show[OAciuP, fmAccP, PlotRange → All]
```

Out[•]=

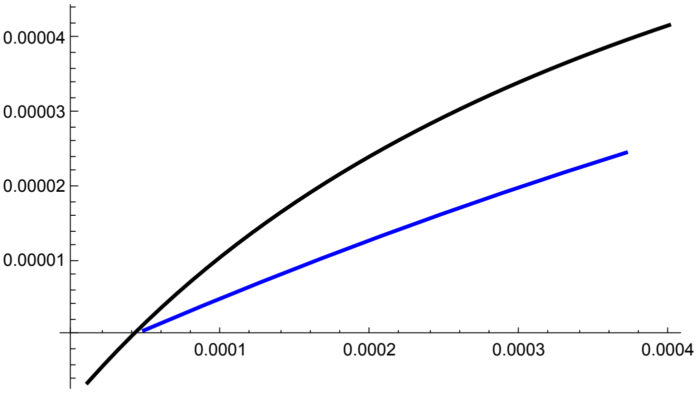


In[•]:=

```
Egs = gsu;
```

##### Accumulate Plots: avgciAciP and ciAciP are state 1 ref curves

*In[•]:=*

```
ToExpression["OAciuP" <> ToString[Evaluate[State]] <> " = OAciuP "];
(* Aciu curve from state of choice BLUE *)
ToExpression["fmAccP" <> ToString[Evaluate[State]] <> " = fmAccP "];
(* Aci curve Farquhar model for kth areole ci, BLACK *)
ToExpression["OcuiP" <> ToString[Evaluate[State]] <> " = OcuiP "];
(*Point data: A vs  Ohmic (gas ex) upper  ci, BLUE *)
ToExpression["McckMP" <> ToString[Evaluate[State]] <> " = McckMP "];
(*Point data: A vs true mean areole avg ci, GREEN *)
ToExpression["MccAvP" <> ToString[Evaluate[State]] <> " = MccAvP "];
(*Point data: A vs FM Av inverse ci, BLACK *)
ToExpression["p" <> ToString[Evaluate[State]] <> " = p "];
(* Upper pdf distribution gs *)
ToExpression["pd" <> ToString[Evaluate[State]] <> " = pd "];
(* Lower pdf distribution gs *)
ToExpression["pu" <> ToString[Evaluate[State]] <> " = pu "];
(* Upper areole distribution gs *)
ToExpression["pl" <> ToString[Evaluate[State]] <> " = pl "];
(* Lower areole distribution gs *)
ToExpression["pT" <> ToString[Evaluate[State]] <> " = pT "];
(* Total areole distribution added in parallel gs
 for water loss CO2 gain  and not for inert gas transit *)
```

##### Accumulate Data

*In[•]:=*

```
ToExpression["gmd" <> ToString[Evaluate[State]] <> " = gmd "];
ToExpression["ɣtd" <> ToString[Evaluate[State]] <> " = ɣtd "];
ToExpression["AkGT" <> ToString[Evaluate[State]] <> " = AkGT "];
ToExpression["Egs" <> ToString[Evaluate[State]] <> " = Egs "];
ToExpression["LFA" <> ToString[Evaluate[State]] <> " = LFA "];
ToExpression["LFAErr" <> ToString[Evaluate[State]] <> " = LFAErr "];
ToExpression["ciUErr" <> ToString[Evaluate[State]] <> " = ciUErr "];
ToExpression["gsuErr" <> ToString[Evaluate[State]] <> " = gsuErr "];
ToExpression["NRMSEU" <> ToString[Evaluate[State]] <> " = NRMSEU "];
ToExpression["RMSEU" <> ToString[Evaluate[State]] <> " = RMSEU "];
ToExpression["OgmErr" <> ToString[Evaluate[State]] <> " = OgmErr "];
ToExpression["MgmkErr" <> ToString[Evaluate[State]] <> " = MgmkErr "];
ToExpression["MgiasckErr" <> ToString[Evaluate[State]] <> " = MgiasckErr"];
```

### 6. Create bimodal distribution of stomatal

### conductances as function of instances on y axis

#### Specify upper and lower gs distributions (normalized to leaf area), alignment (1,0), and # of areoles for discretization (Anum)

*In[•]:=*

```
State = 6;
align = alignlist〚State〛;
(* set alighment to 1 for upper low matched to lower low gs,
or 0 for upper low matched to lower high gs *)
(* number of areoles *)
```

*In[•]:=*

```
ToExpression["γu=" <> "Dsu" <> ToString[Evaluate[State]]]
```

*Out[•]=*

$$1.32981\, e^{-22.2222\,(-0.85+x)^2} + 6.64904\, e^{-555.556\,(-0.1+x)^2}$$

*In[•]:=*

```
ToExpression["γl=" <> "Dsl" <> ToString[Evaluate[State]]]
```

*Out[•]=*

0.01

#### Find normalization condition: Laisk eq 4 such that y axis is proportion of all stomata/leaf area characterized by that conductance value given by the x axis

*In[•]:=*

$$\text{norm} = \text{Re}\left[\int_0^{\infty} \gamma u \, dx\right]$$

*Out[•]=*

0.999785

*In[•]:=*

```
γun = γu / norm
```

*Out[•]=*

$$1.00021 \left(1.32981\, e^{-22.2222\,(-0.85+x)^2} + 6.64904\, e^{-555.556\,(-0.1+x)^2}\right)$$

*In[•]:=*

$$\text{Re}\left[\int_0^{\infty} \gamma un \, dx\right]$$

*Out[•]=*

1.

*In[•]:=*

```
p = Plot[γun, {x, 0, xrange}, PlotRange → All, PlotStyle → {clist〚State〛, Thick}]
```

*Out[•]=*

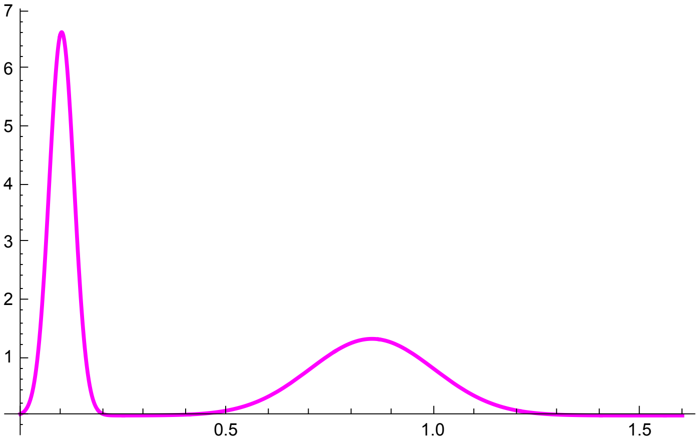


#### What is the mean values of this distribution of conductances?

*In[•]:=*

$$\text{gsu} = \text{Re}\left[\int_0^\infty \gamma\text{un}\; x\, dx\right]$$

*Out[•]=*

```
0.475104
```

#### Try to discretize gs; first find the bounding gs values from low to high that describe equal fractions of leaf area

*In[•]:=*

```
Clear[y]
```

*In[•]:=*

```
gint = Table[0, Anum];
```

*In[•]:=*

```
areole = Table[0, Anum];
```

*In[•]:=*

$$\text{Do}\Big[\text{sol} = \text{NSolve}\left[\int_0^y \gamma\text{un}\, dx == i / \text{Anum}, y, \text{Reals}\right];$$

```
 areole〚i〛 = i / Anum - (i - 1) / Anum;
 y = y /. sol;
 gint〚i〛 = y〚1〛;
 Clear[y], {i, 1, Anum - 1}]
```

*In[•]:=*

$$\text{SolL} = \text{NSolve}\left[\int_0^y \gamma\text{un}\, dx == .99999, y, \text{Reals}\right]$$

*Out[•]=*

```
{{y → 1.46613}}
```

*In[•]:=*

```
yL = y /. SolL
```

*Out[•]=*

```
{1.46613}
```

In[•]:=
```
gint〚Anum〛 = yL〚1〛
```

Out[•]=
```
1.46613
```

##### Find the average value of gs for each of these intervals and add cuticular conductance in parallel

In[•]:=
```
gdisc = Table[0, Length[gint]];
```

In[•]:=
$$\text{gdisc}[\![1]\!] = \text{ctk} + \text{Re}\left[\int_{0}^{\text{gint}[\![1]\!]} \gamma\text{un}\ x \, dx\right]$$

Out[•]=
```
0.000283651
```

In[•]:=
$$\text{Do}\left[\text{gdisc}[\![i]\!] = \text{ctk} + \text{Re}\left[\int_{\text{gint}[\![i-1]\!]}^{\text{gint}[\![i]\!]} \gamma\text{un}\ x \, dx\right], \{i, 2, \text{Anum}\}\right]$$

##### gdisc are the average conductances for each equal area patch of areole (1/L): sum them up to find the global average (equal weights add to 1)

In[•]:=
$$\sum_{i=1}^{\text{Anum}} \text{gdisc}[\![i]\!]$$

Out[•]=
```
0.475089
```

---

#### Lower surface

##### Try to discretize gs; first find the bounding gs values from low to high that describe equal fractions of leaf area

*In[•]:=*

```
AvkMcc = 10^6 Av /. cc → cckM /. cu → calist〚8〛; (* areole scale Farquhar model *)
```

##### Find totals at leaf level for different representations of total A

*In[•]:=*

```
10^6 Total[Aksol] / Anum (* Areole  solutions for Ak *)
```

*Out[•]=*

```
19.4686
```

*In[•]:=*

```
10^6 Total[Aktot] (* Sum upper and lower CO2 fluxes for each areole *)
```

*Out[•]=*

```
19.4686
```

*In[•]:=*

```
Total[AvkMcc] / Anum
 (* Areole scale Farquahr model mean, should be exactly Aktot *)
```

*Out[•]=*

```
19.4686
```

*In[•]:=*

```
10^6 Av /. cc → Total[cckM] / Anum
   (* Farquhar model inverted at leaf scale based on average areole mean ci *)
```

*Out[•]=*

```
20.0142
```

##### Check upper and lower individual areole fluxes of CO2:

*In[•]:=*

```
AUksol = Table[0, Anum];
ALksol = Table[0, Anum];
Do[AUksol〚i〛 = gdisc〚i〛/1.6 (cu - ciUk〚i〛) /. cu → calist〚8〛, {i, 1, Anum}];
Do[ALksol〚i〛 = gdiscl〚i〛/1.6 (clow - ciLk〚i〛), {i, 1, Anum}];
AUksol 10^6 Anum;
ALksol 10^6 Anum;
(AUksol + ALksol) 10^6 Anum;
Total[ALksol] (* Expected value zero *)
```

*Out[•]=*

```
0.
```

*In[•]:=*

---

### Find Ohmic Equivalent terms as observed by gas exchange (assuming here than ct, ctk=0 so all fluxes over upper surface only.)

*In[•]:=*

```
AkGT = Total[Aktot];
(* Gas ex measures total CO2 flux into leaf: for some experiments lower
   is net zero aso thia represents total CO2 into upper surface *)
```

##### Ohmic model ci,u based on observed upper surface gx (AkGT, gsu)

*In[•]:=*

```
Ocui = cu - 1.6 AkGT / gsu /. cu → calist〚8〛
```

*Out[•]=*

```
0.000334434
```

#### Areole (true) ci measures and aggregates (mean across areoles ))

*In[•]:=*

```
ciukM = Total[ciUk] / Anum;
```

*In[•]:=*

```
cilkM = Total[ciLk] / Anum;
```

*In[•]:=*

```
McckM = Total[cckM] / Anum ;(* mean of cc's across areoles *)
```

*In[•]:=*

```
McikM = Total[cikM] / Anum; (* mean of average ci's across areoles *)
```

*In[•]:=*

```
dcikM = Total[dcik] / Anum; (* average dci across all areoles *)
```

```
In[•]:= Mgmk = AkGT / (McikM - McckM)
Out[•]=
        0.2

In[•]:= Mgiasck = AkGT / (3 (ciukM - McikM))
Out[•]=
        1.57031

In[•]:= MgmkErr = (gm - Mgmk) / gm;
        MgiasckErr = (giasc - Mgiasck) / giasc;
```

##### Inverse modeling of Ohmic avg ci, ciu, cc from true FM fed A averaged across leaf surface and true gm, giasc compared to areole mean quantities:<br>Expected to hold for all sims (Check) as products of areole specific properties with constants (gm, giasc) should be well-behaved.

```
In[•]:= MccAv = cc /. FindRoot[AkGT == Av, {cc, McckM}]
Out[•]=
        0.000160823

In[•]:= MciAv = MccAv + AkGT / gm
Out[•]=
        0.000258166

In[•]:= MciAVErr = 100 (McikM - MciAv) / McikM
Out[•]=
        1.61335

In[•]:= MciuAv = MciAv + AkGT / (3 giasc)
Out[•]=
        0.000262298

In[•]:= MciuAvErr = 100 (ciukM - MciuAv) / ciukM
Out[•]=
        1.58833
```

##### Ohmic gm inference based on current observed gias,c AkGT and inverted FM to get Ohmic cc (MccAv)

```
In[•]:= Ogm = AkGT / (Ocui - MccAv)
Out[•]=
        0.112139
```

##### Ohmic errors relative to true areole means: This comparison is valid if areole means behave well above

*In[•]:=*

```
ciUErr = 100 (ciukM - Ocui) / ciukM
   (* Percent error of upper ci calculated gas ex vs true areole mean value *)
```

*Out[•]=*

```
-25.4761
```

*In[•]:=*

```
gsuErr = 100 (gsu - (1.6 AkGT / (cu - MciuAv))) / gsu /.
  cu → calist〚8〛 (* Percent error in gsu relative to value
    that gives correct Fm expected value in OHmic calculation. *)
```

*Out[•]=*

```
52.3854
```

*In[•]:=*

```
OgmErr = 100 (gm - Ogm) / gm
```

*Out[•]=*

```
43.9305
```

#### Plot A/ci results

*In[•]:=*

```
fmcc = 10^-6 Table[10 i, {i, 1, 40}];
```

*In[•]:=*

```
fmA = Av /. cc → fmcc;
```

*In[•]:=*

```
fmAcc = Transpose[{fmcc, fmA}];
fmAccP = ListPlot[fmAcc, PlotStyle → Black, Joined → True];
(* True Farquhar model A/ci relation at areole scale *)
```

*In[•]:=*

```
OcuiP = ListPlot[{{Ocui, AkGT}}, PlotStyle → Blue]; (* gas x cui *)
```

*In[•]:=*

```
McckMP = ListPlot[{{McckM, AkGT}}, PlotStyle → Green];
(* Measured A vs actual mean areole average ci*)
```

*In[•]:=*

```
MccAvP = ListPlot[{{MccAv, AkGT}}, PlotStyle → Black];
(* Measured A vs FM Av inverse cc*)
```

In[•]:=

```
Show[McckMP, MccAvP] (*Black dot should cover green dot*)
```

Out[•]=

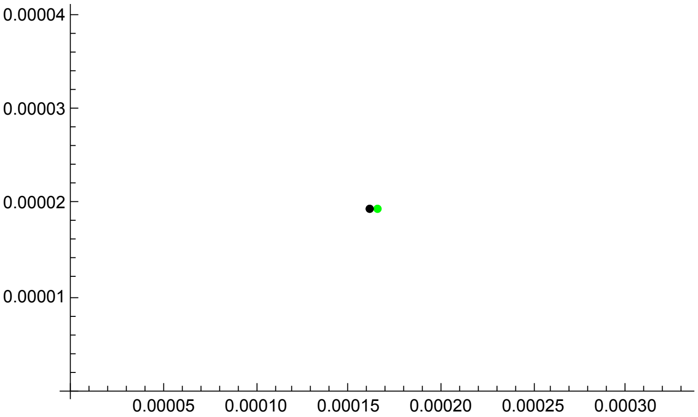


In[•]:=

```
Show[fmAccP, OcuiP, MccAvP] (* Black is Fm cc, Blue dot is GX value ciu *)
```

Out[•]=

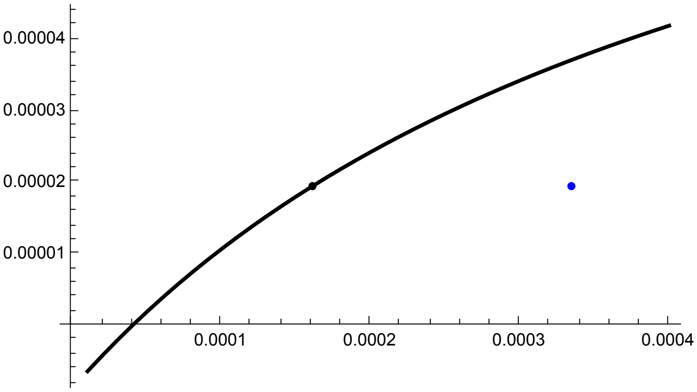


#### Scaled A/ci curves at areole scale: ‘acik’ is areole avg ci and A from solution so should follow FM; aciUk is ciU vs sum of upper and lower fluxes (should be equal to Aksol).

In[•]:=

```
Acik = Transpose[{10^6 cikM, 10^6 Aksol}];
AciUk = Transpose[{10^6 ciUk, 10^6 Anum Aktot}];
AUciUk = Transpose[{10^6 ciUk, 10^6 Anum AUksol}];
```

In[•]:=

```
AcikP = ListPlot[Acik, PlotStyle → {Red, Thick}];
```

In[•]:=

```
AciUkP = ListPlot[AciUk, PlotStyle → {Blue, Thick}];
```

In[•]:=

```
AUciUkP = ListPlot[AUciUk, PlotStyle → {Magenta, Thick}];
```

In[•]:=

```
scfmAci = Transpose[{10^6 fmcc, 10^6 fmA}];
scfmAciP = ListPlot[scfmAci, PlotStyle → {Black, Thick}, Joined → True];
(* True Farquhar model A/ci relation at areole scale *)
```

In[•]:=

```
scOcuiP = ListPlot[{{10^6 Ocui, 10^6 AkGT}},
   PlotStyle → Blue, PlotMarkers → "OpenMarkers"]; (* gas x cui *)
```

*In[•]:=*

```
Show[scfmAciP, AUciUkP, AciUkP, AcikP, scOcuiP, PlotRange → All, AxesOrigin → {0, 0},
 AxesStyle → Directive[Black, 28], ImageSize → 600, AspectRatio → 1]
```

*Out[•]=*

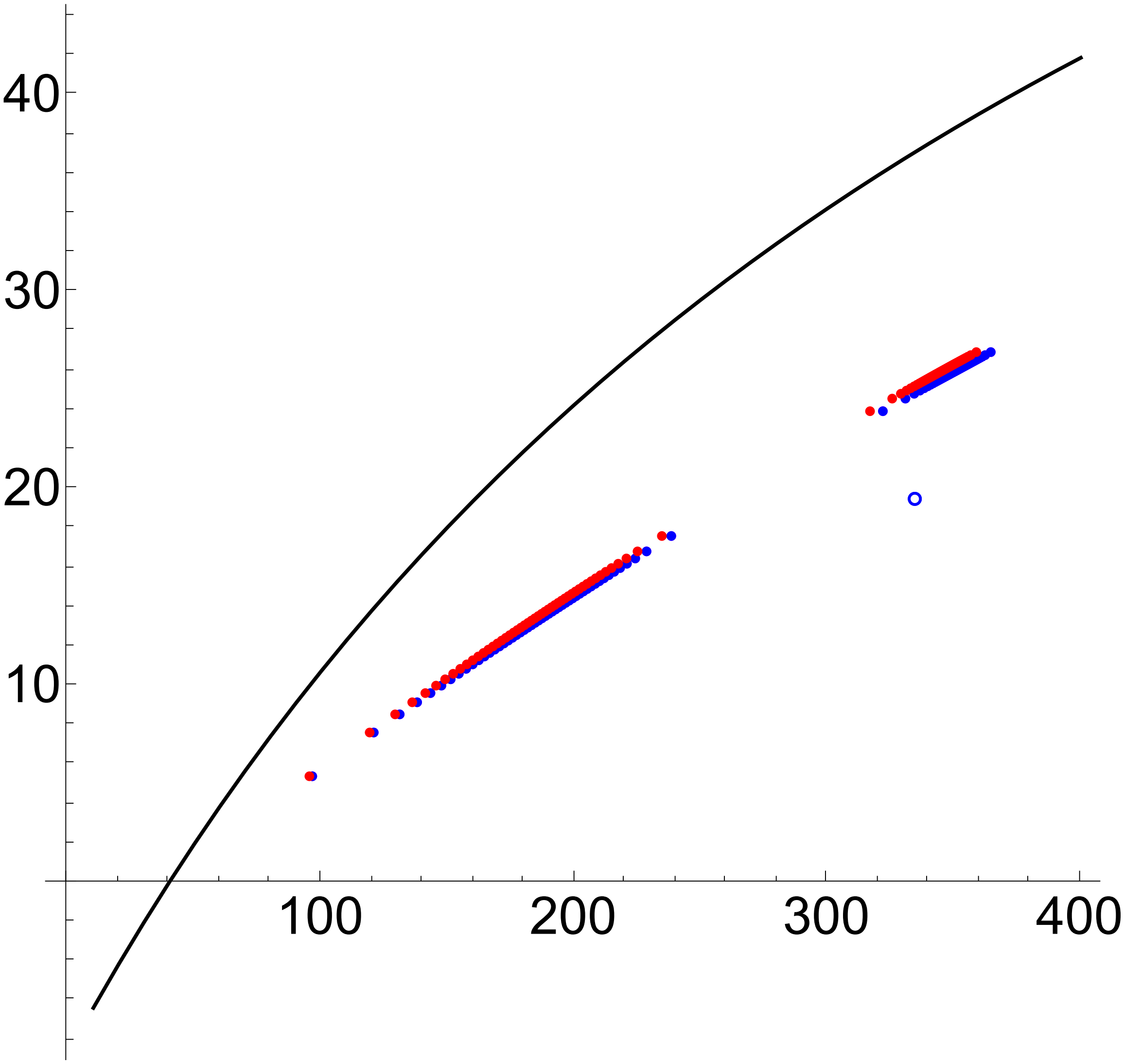


#### Build A Ociu curve from all solutions

*In[•]:=*

```
sol〚1〛;
```

*In[•]:=*

```
AllOcui = Table[0, Length[calist]];

AllAkGT = Table[0, Length[calist]];
```

*In[•]:=*

```
Do[ca = calist〚j〛;
  Aksol = Ak /. sol〚j〛 /. cu → calist〚j〛;
  fcsol = fc /. sol〚j〛 /. cu → calist〚j〛;
  ciUk = fcsol /. z → 0 /. cu → calist〚j〛;
  ciLk = fcsol /. z → L /. cu → calist〚j〛;
  clow = cl /. sol〚j〛 /. cu → calist〚j〛;
  AkGT = Total[Aksol] / Anum;
  Ocui = cu - 1.6 AkGT / (gsu + gsl) (* Ohmic upper ci*) /. cu → calist〚j〛;
  AllOcui〚j〛 = Ocui;
  AllAkGT〚j〛 = AkGT;
  OAciu = Transpose[{AllOcui, AllAkGT}], {j, 1, Length[calist]}];
```

*In[•]:=*

```
OAciuP = ListPlot[OAciu, PlotStyle → Blue, Joined → True];
(* State 1 ref curve gasx cui *)
```

##### Black line is Farquhar model and areole scale true relation, Red is gas ex A/ci based on Ohmic ci_avg using Ogiasc, Blue is Ohmic A/ciu.

*In[•]:=*

```
Show[OAciuP, fmAccP, PlotRange → All]
```

*Out[•]=*

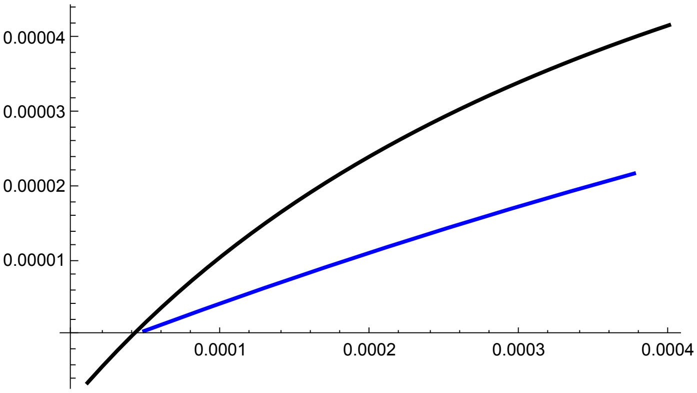


*In[•]:=*

```
Egs = gsu;
```

#### Accumulate Plots: avgciAciP and ciAciP are state 1 ref curves

*In[•]:=*

```
ToExpression["OAciuP" <> ToString[Evaluate[State]] <> " = OAciuP "];
(* Aciu curve from state of choice BLUE *)
ToExpression["fmAccP" <> ToString[Evaluate[State]] <> " = fmAccP "];
(* Aci curve Farquhar model for kth areole ci, BLACK *)
ToExpression["OcuiP" <> ToString[Evaluate[State]] <> " = OcuiP "];
(*Point data: A vs  Ohmic (gas ex) upper  ci, BLUE *)
ToExpression["McckMP" <> ToString[Evaluate[State]] <> " = McckMP "];
(*Point data: A vs true mean areole avg ci, GREEN *)
ToExpression["MccAvP" <> ToString[Evaluate[State]] <> " = MccAvP "];
(*Point data: A vs FM Av inverse ci, BLACK *)
ToExpression["p" <> ToString[Evaluate[State]] <> " = p "];
(* Upper pdf distribution gs *)
ToExpression["pd" <> ToString[Evaluate[State]] <> " = pd "];
(* Lower pdf distribution gs *)
ToExpression["pu" <> ToString[Evaluate[State]] <> " = pu "];
(* Upper areole distribution gs *)
ToExpression["pl" <> ToString[Evaluate[State]] <> " = pl "];
(* Lower areole distribution gs *)
ToExpression["pT" <> ToString[Evaluate[State]] <> " = pT "];
(* Total areole distribution added in parallel gs
 for water loss CO2 gain  and not for inert gas transit *)
```

#### Accumulate Data

*In[•]:=*

```
ToExpression["gmd" <> ToString[Evaluate[State]] <> " = gmd "];
ToExpression["γtd" <> ToString[Evaluate[State]] <> " = γtd "];
ToExpression["AkGT" <> ToString[Evaluate[State]] <> " = AkGT "];
ToExpression["Egs" <> ToString[Evaluate[State]] <> " = Egs "];
ToExpression["LFA" <> ToString[Evaluate[State]] <> " = LFA "];
ToExpression["LFAErr" <> ToString[Evaluate[State]] <> " = LFAErr "];
ToExpression["ciUErr" <> ToString[Evaluate[State]] <> " = ciUErr "];
ToExpression["gsuErr" <> ToString[Evaluate[State]] <> " = gsuErr "];
ToExpression["NRMSEU" <> ToString[Evaluate[State]] <> " = NRMSEU "];
ToExpression["RMSEU" <> ToString[Evaluate[State]] <> " = RMSEU "];
ToExpression["OgmErr" <> ToString[Evaluate[State]] <> " = OgmErr "];
ToExpression["MgmkErr" <> ToString[Evaluate[State]] <> " = MgmkErr "];
ToExpression["MgiasckErr" <> ToString[Evaluate[State]] <> " = MgiasckErr"];
```

### Results

*In[•]:=*

```
AkGTt = {AkGT1, AkGT2, AkGT3, AkGT4, AkGT5, AkGT6}
 (* Total of all areole k photosynthesis from FM(mean ci of kth areole)*)
```

*Out[•]=*

```
{0.0000274432, 0.0000271309, 0.0000265469, 0.0000258719, 0.000024663, 0.0000218401}
```

*In[•]:=*

```
Egst = {Egs1, Egs2, Egs3, Egs4, Egs5, Egs6}
 (* gsu for E in upper cuvette, used to predict ciu from A, cu *)
```

*Out[•]=*

```
{0.600007, 0.575121, 0.551131, 0.52536, 0.499994, 0.475089}
```

*In[•]:=*

```
ciUErrt = {ciUErr1, ciUErr2, ciUErr3, ciUErr4, ciUErr5, ciUErr6}
 (* Percent error of Ohmic upper ci versus true areole avg,
 (true-apparent)/true *)
```

*Out[•]=*

```
{-1.21044, -1.79969, -3.595, -5.84325, -10.8907, -25.4761}
```

*In[•]:=*

```
gsuErrt = {gsuErr1, gsuErr2, gsuErr3, gsuErr4, gsuErr5, gsuErr6}
 (* Percent error in gsu if corrected to value expected from MciAv and AkGT,
 (true-apparent)/true.*)
```

*Out[•]=*

```
{5.99579, 8.37372, 15.0274, 21.4222, 32.5839, 52.3854}
```

*In[•]:=*

```
NRMSEUT = {NRMSEU1, NRMSEU2, NRMSEU3, NRMSEU4, NRMSEU5, NRMSEU6}
```

*Out[•]=*

```
{0.249599, 0.290878, 0.382079, 0.491427, 0.640078, 0.821242}
```

*In[•]:=*

```
RMSEUT = {RMSEU1, RMSEU2, RMSEU3, RMSEU4, RMSEU5, RMSEU6}
```

*Out[•]=*

```
{0.149761, 0.16729, 0.210576, 0.258176, 0.320035, 0.390163}
```

*In[•]:=*

```
OgmErrt = {OgmErr1, OgmErr2, OgmErr3, OgmErr4, OgmErr5, OgmErr6}
```

*Out[•]=*

```
{7.10387, 8.53414, 12.6743, 17.2536, 26.0238, 43.9305}
```

*In[•]:=*

```
MgmkErrt = {MgmkErr1, MgmkErr2, MgmkErr3, MgmkErr4, MgmkErr5, MgmkErr6}
```

*Out[•]=*

$\{0., -1.38778 \times 10^{-16}, -6.93889 \times 10^{-16},$
$-2.77556 \times 10^{-16}, -6.93889 \times 10^{-16}, -8.32667 \times 10^{-16}\}$

*In[•]:=*

```
MgiasckErrt =
 {MgiasckErr1, MgiasckErr2, MgiasckErr3, MgiasckErr4, MgiasckErr5, MgiasckErr6}
```

*Out[•]=*

$\{6.50447 \times 10^{-15}, -4.24205 \times 10^{-15}, -2.82803 \times 10^{-15},$
$-9.89811 \times 10^{-16}, 7.77708 \times 10^{-15}, 4.24205 \times 10^{-15}\}$

#### Distributions

*In[•]:=*

```
Show[p1, p2, p3, p4, p5, p6, PlotRange → All,
 AxesStyle → Directive[Black, 28], PlotStyle → {Thick}, AspectRatio → 1]
```

*Out[•]=*

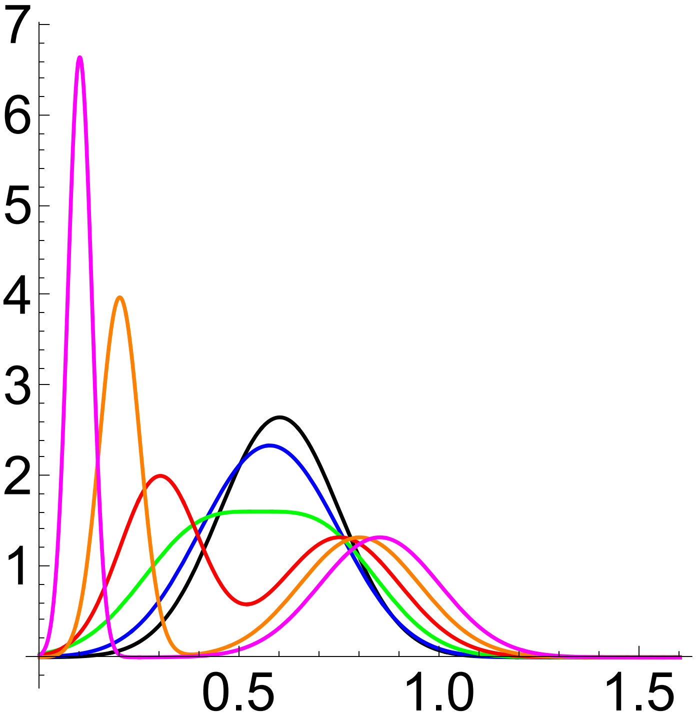

*In[•]:=*

```
Show[pu1, pu2, pu3, pu4, pu5, pu6, AxesStyle → Directive[Black, 18], PlotRange → All]
Show[pl6, pl2, pl3, pl4, pl5, pl1, AxesStyle → Directive[Black, 18], PlotRange → All]
Show[pT1, pT2, pT3, pT4, pT5, pT6, AxesStyle → Directive[Black, 18],
 PlotRange → {{0, 100}, {0, 2}}, AxesOrigin → {0, 0}]
```

*Out[•]=*

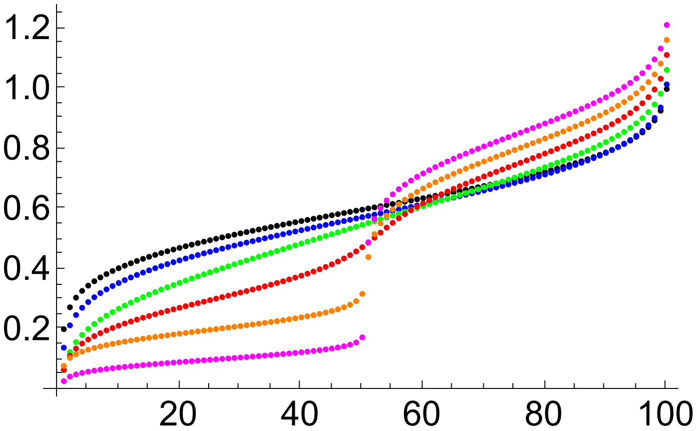


*Out[•]=*

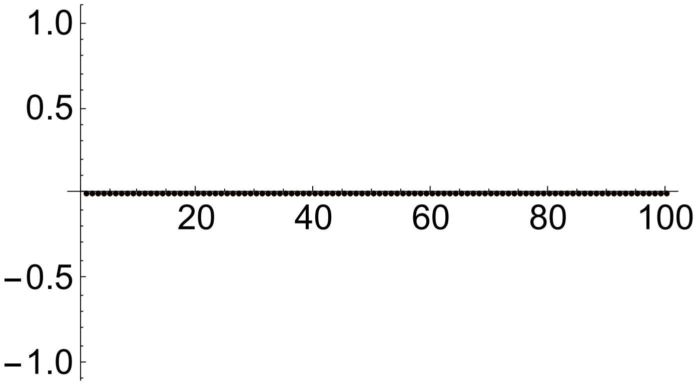


*Out[•]=*

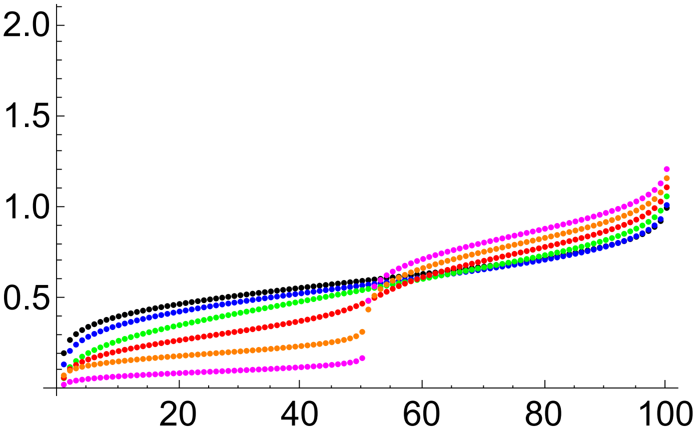

#### A/ci plots

*In[•]:=*

```
Show[fmAccP1, OAciuP1, OcuiP1, OcuiP2, OcuiP3, OcuiP4, OcuiP5,
 OcuiP6, PlotRange → {{.00032, .00035}, {.000019, .0000265}},
 AxesOrigin → {.00032, .000019}, AxesStyle → Directive[Black, 28],
 PlotStyle → {Black, Thick}, ImageSize → 800, AspectRatio → 2 / 3]
```

*Out[•]=*

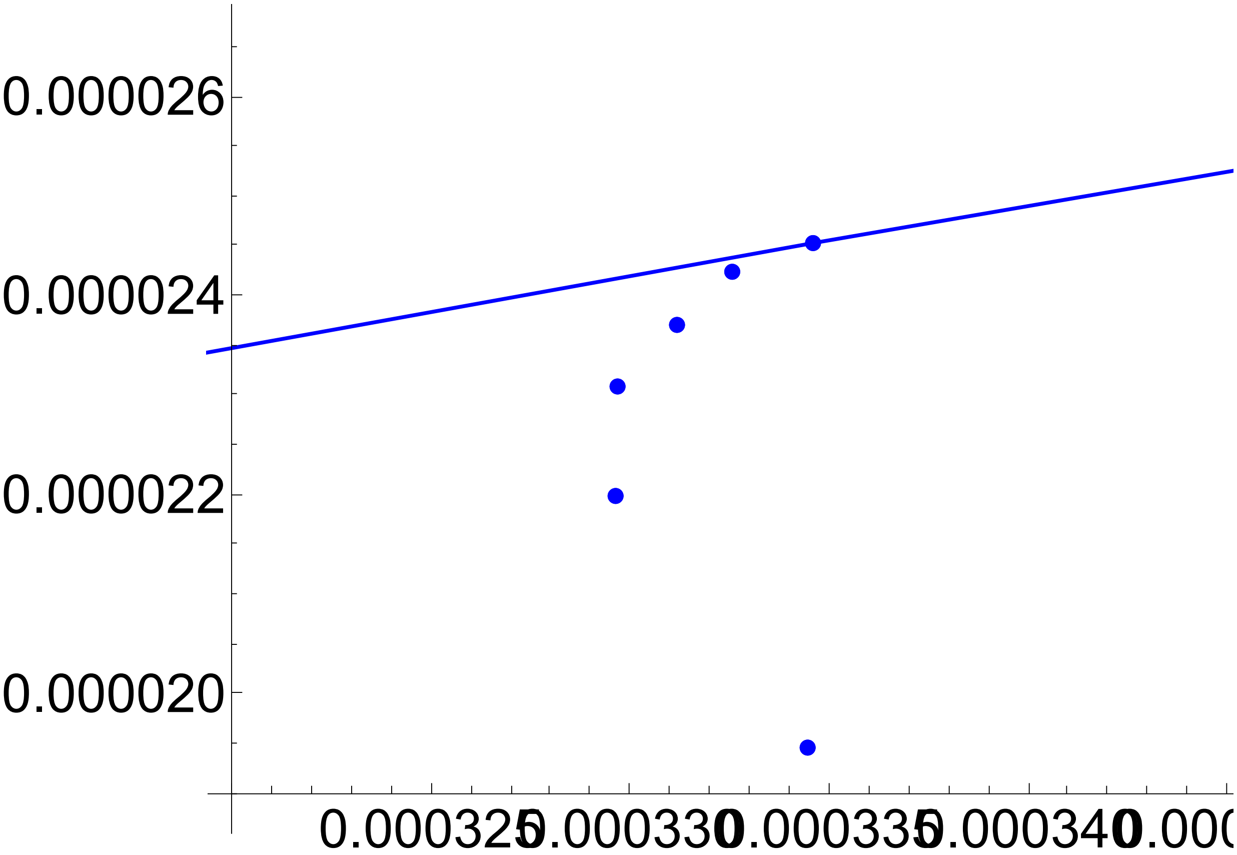

*In[•]:=*

```
Show[scfmAciP, AUciUkP, AciUkP, AcikP, scOcuiP,
 PlotRange → {{210, 350}, {0, 40}}, AxesOrigin → {210, 0},
 AxesStyle → Directive[Black, 28], ImageSize → 600, AspectRatio → 1]
```

*Out[•]=*

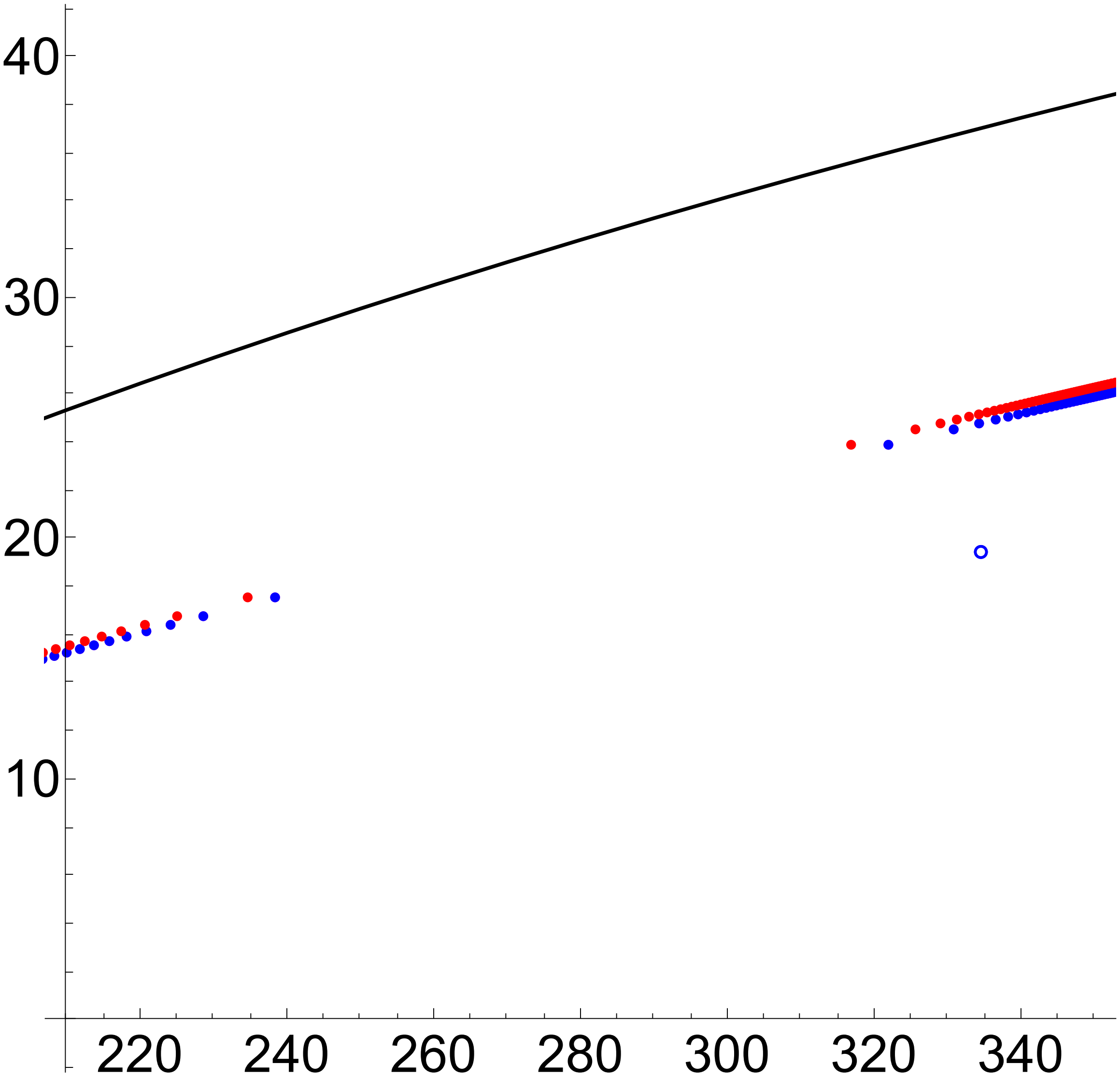


*In[•]:=*

```
(*Show[fmAciP1, McikMP1, McikMP2, McikMP3,
 McikMP4, McikMP5, McikMP6, PlotRange → All,
 AxesStyle → Directive[Black, 28], PlotStyle → {Black, Thick} ]*)
```

*In[•]:=*

```
(*Show[fmAciP1, MciAvP1, MciAvP2, MciAvP3,
 MciAvP4, MciAvP5, MciAvP6, PlotRange → All,
 AxesStyle → Directive[Black, 28], PlotStyle → {Black, Thick} ]*)
```

#### Check that true areole mean ci’s recover true material properties gm, giasc

*In[•]:=*

```
ListPlot[Transpose[{NRMSEUT, MgmkErrt}],
 AxesStyle → Directive[Black, 28], PlotRange → All, PlotStyle → {Black, Thick},
 ImageSize → 600, AspectRatio → 1, AxesOrigin → {0, 0}]
```

*Out[•]=*

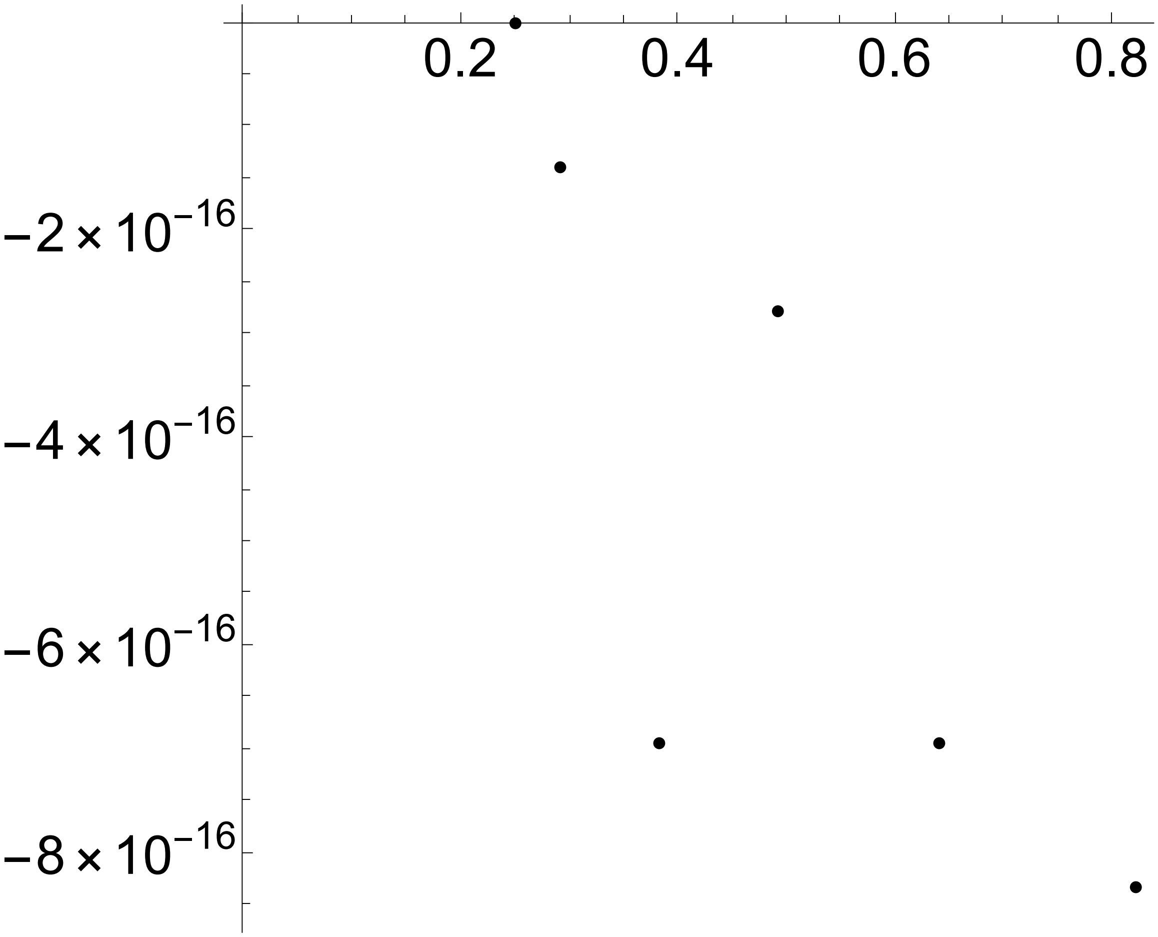

*In[•]:=*

```
ListPlot[Transpose[{NRMSEUT, MgiasckErrt}],
 AxesStyle → Directive[Black, 28], PlotRange → All, PlotStyle → {Black, Thick},
 ImageSize → 600, AspectRatio → 1, AxesOrigin → {0, 0}]
```

*Out[•]=*

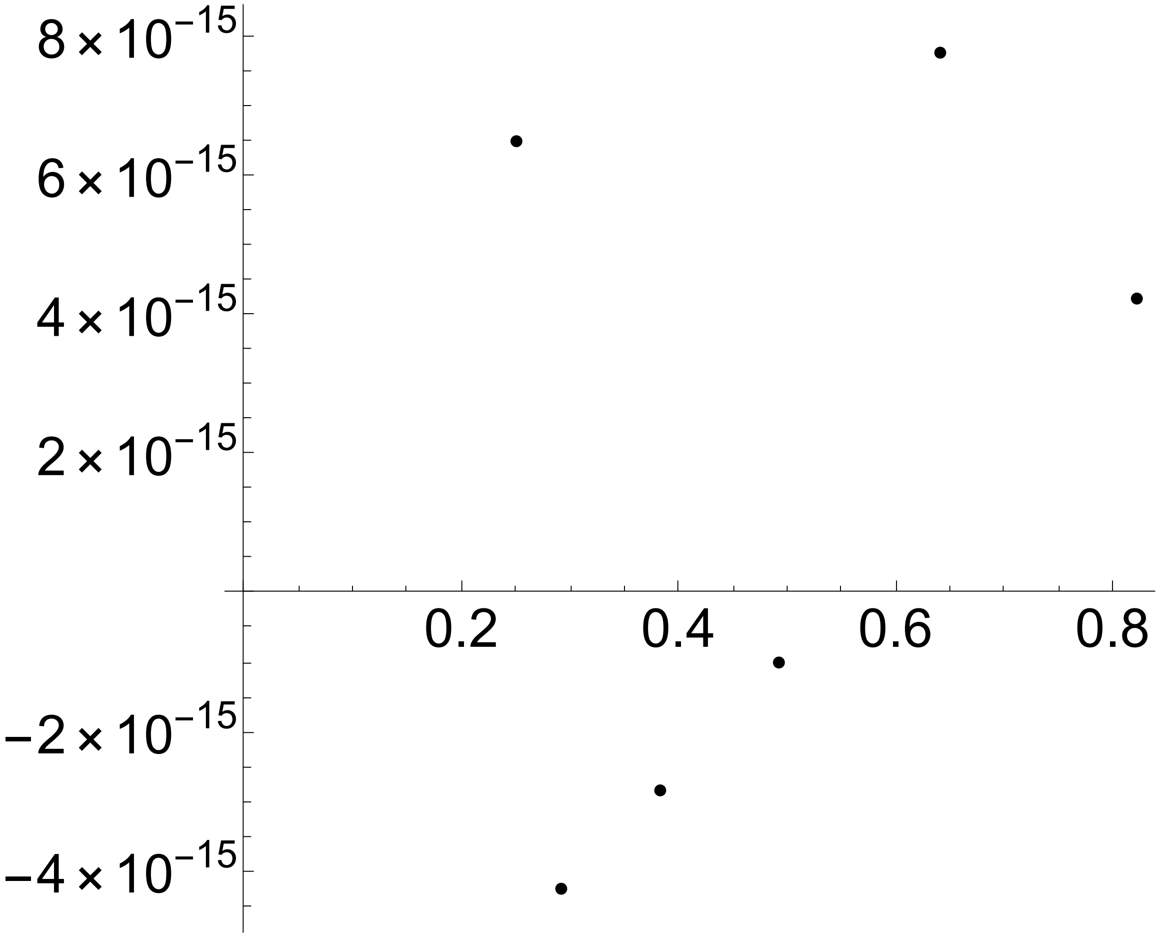

#### Errors in GX inferred ci (using ciL=clow) versus true areole means

*In[•]:=*

```
ListPlot[Transpose[{NRMSEUT, -ciUErrt}], AxesStyle → Directive[Black, 28],
 PlotRange → {{0.125, 0.9}, {0, 30}}, PlotStyle → {Black, Thick},
 ImageSize → 600, AspectRatio → 1, AxesOrigin → {0.125, 0}]
```

*Out[•]=*

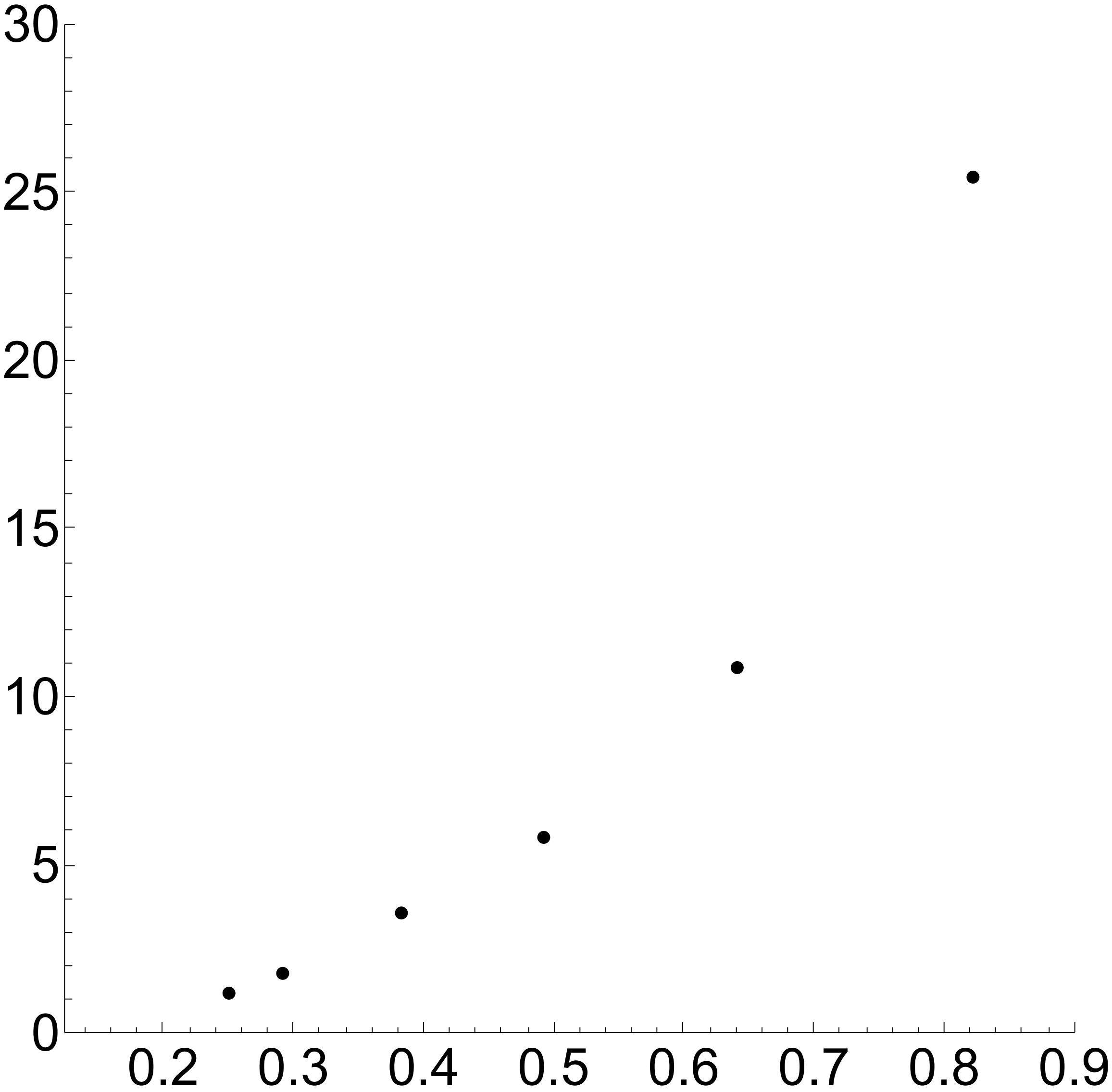

#### Errors in GX inferred conductances versus true (specified) properties

*In[●]:=*

```
ListPlot[Transpose[{NRMSEUT, -gsuErrt}], AxesStyle → Directive[Black, 28],
 PlotStyle → {Black, Thick}, PlotRange → {{0.125, 0.9}, {0, -70}},
 ImageSize → 600, AspectRatio → 1, AxesOrigin → {0.125, -70}]
```

*Out[●]=*

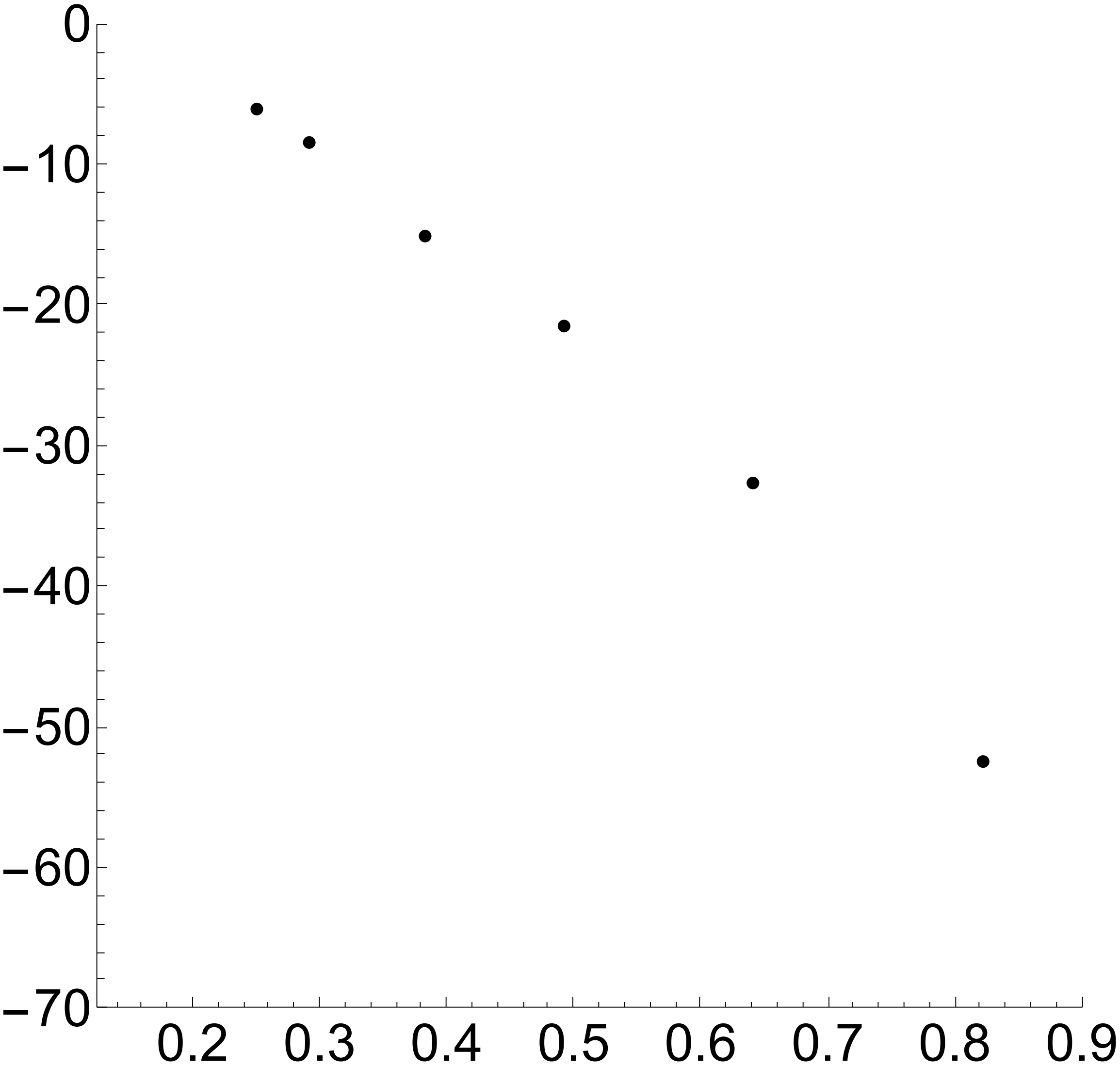

*In[•]:=*

```
ListPlot[Transpose[{NRMSEUT, -OgmErrt}], AxesStyle → Directive[Black, 28],
 PlotRange → {{0.125, 0.9}, {0, -50}}, PlotStyle → {Black, Thick},
 ImageSize → 600, AspectRatio → 1, AxesOrigin → {0.125, -50}]
```

*Out[•]=*

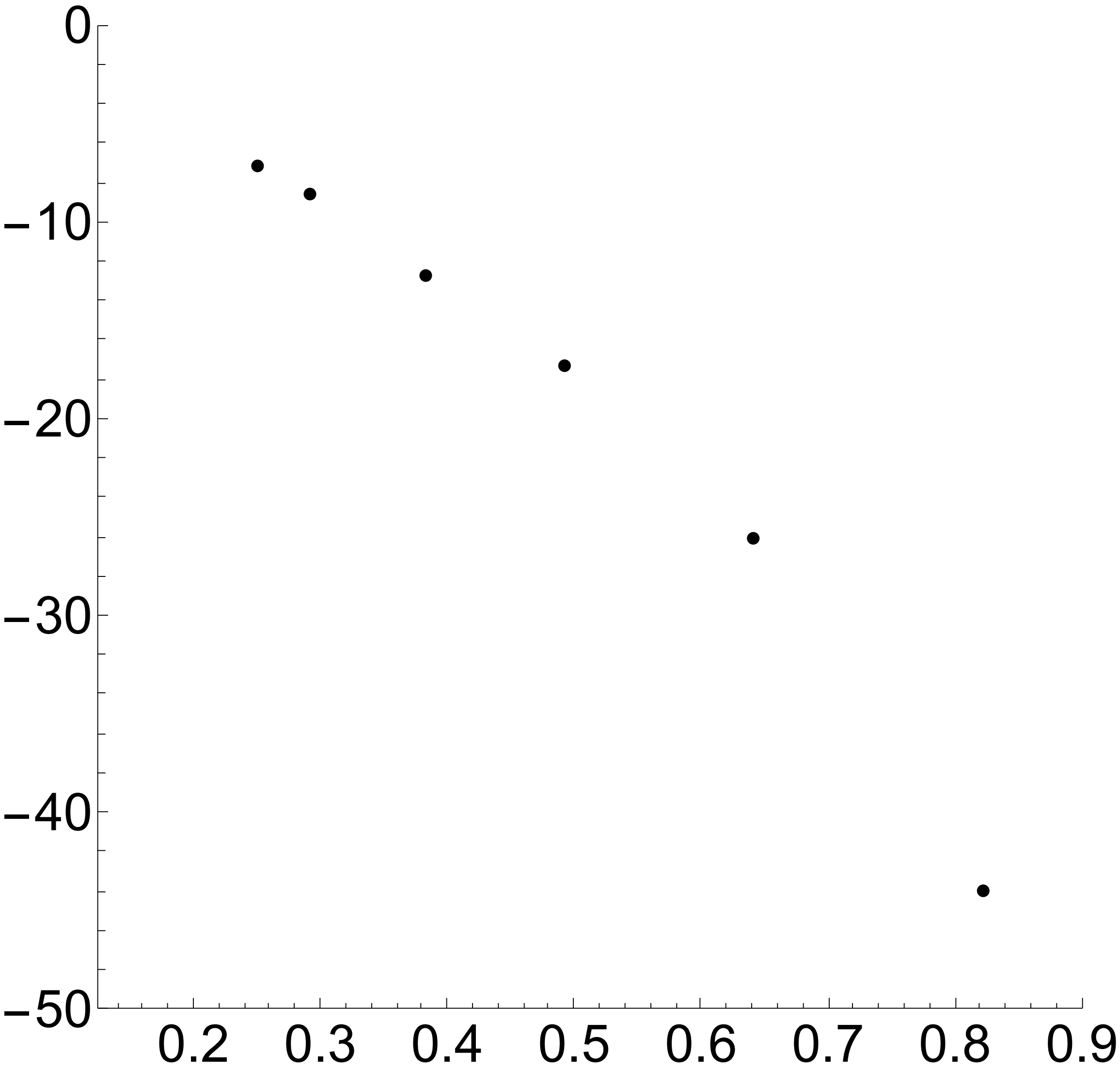

Errors in corrected GX inferences that make use of giascRef gias (assumed invariant) and cil=clow (zero net lower A):
1. Assume giasc invariant as anatomical and so walk up from clow to find corrected ciu
2. A is true: use A and corrected ciu to find ‘unsaturation’ corrected gsu
3. Walk down to find corrected ciavg using corrected ciu and giascREf
4. Inverse FM of A finds cc which with corrected ciavg and A defines gm corrected

Variables plotted versus states

*In[•]:=*

```
ListPlot[AkGTt, AxesStyle → Directive[Black, 28],
 PlotStyle → {Black, Thick}, ImageSize → 600, AspectRatio → 1]
```

*Out[•]=*

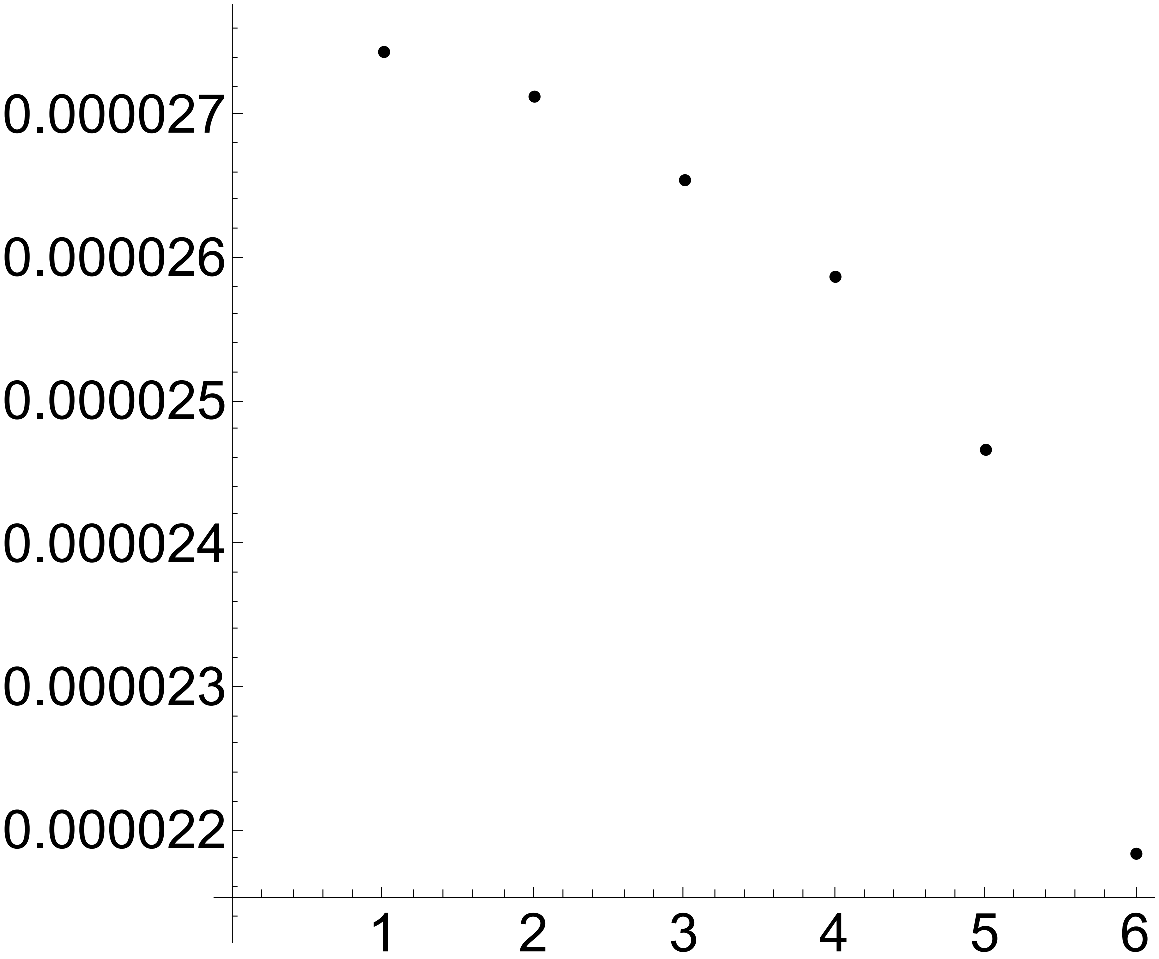

*In[•]:=*

```
ListPlot[Egst, AxesStyle → Directive[Black, 28],
 PlotStyle → {Black, Thick}, ImageSize → 600, AspectRatio → 1]
```

*Out[•]=*

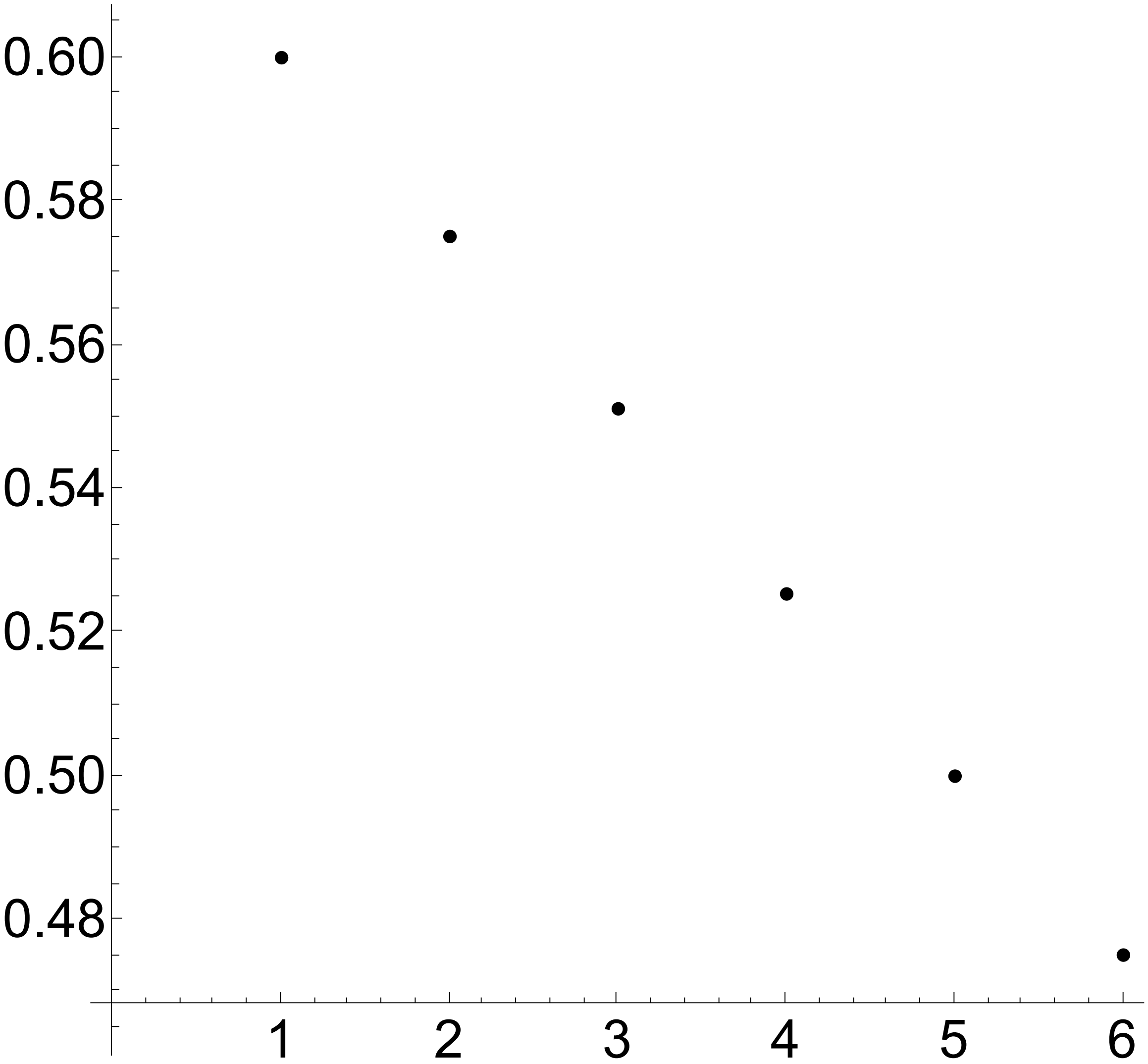

*In[•]:=*

```
ListPlot[ciUErrt, AxesStyle → Directive[Black, 28],
 PlotStyle → {Black, Thick}, ImageSize → 600, AspectRatio → 1]
```

*Out[•]=*

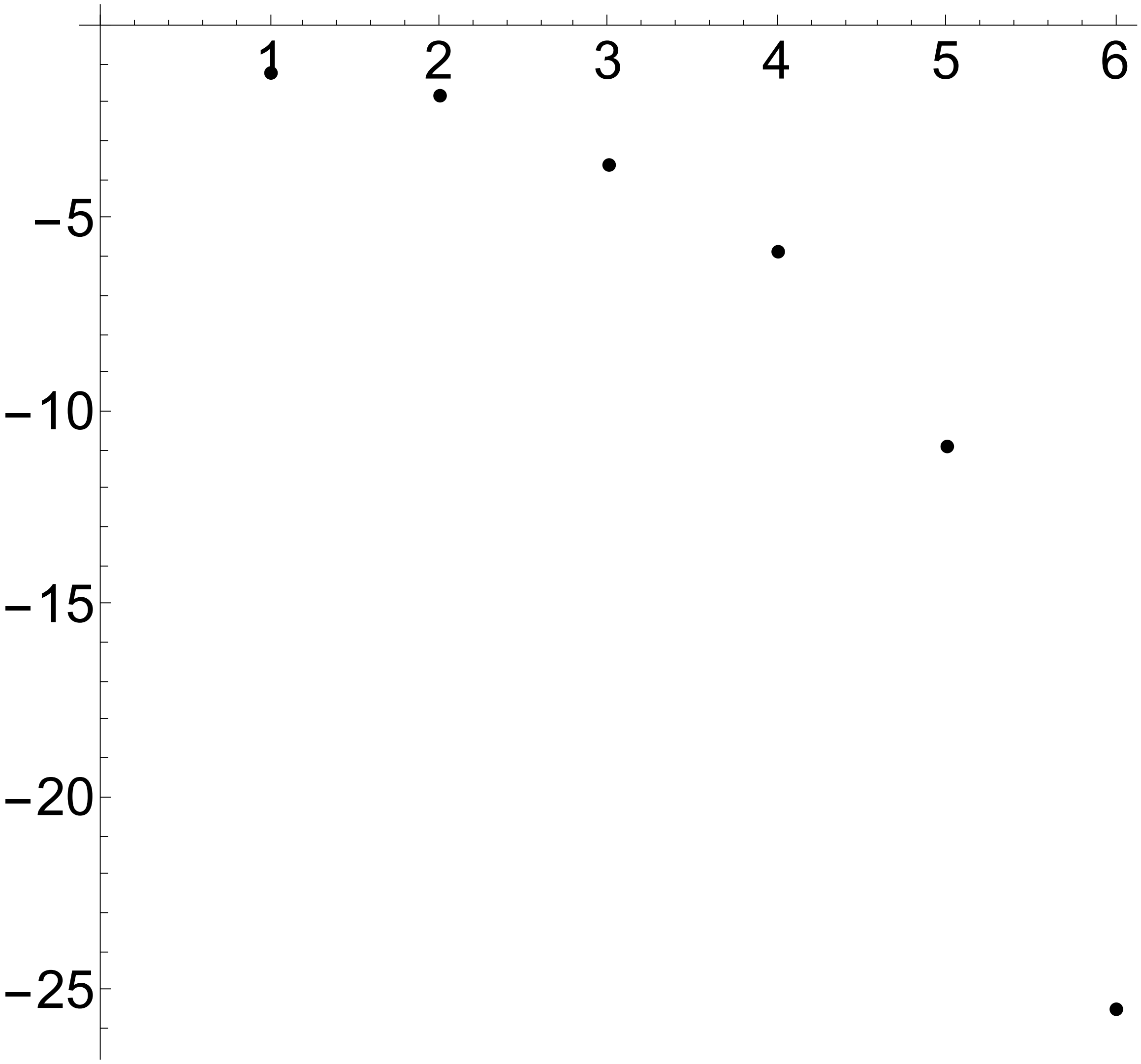

*In[•]:=*

```
ListPlot[gsuErrt, AxesStyle → Directive[Black, 28], PlotStyle → {Black, Thick}]
```

*Out[•]=*

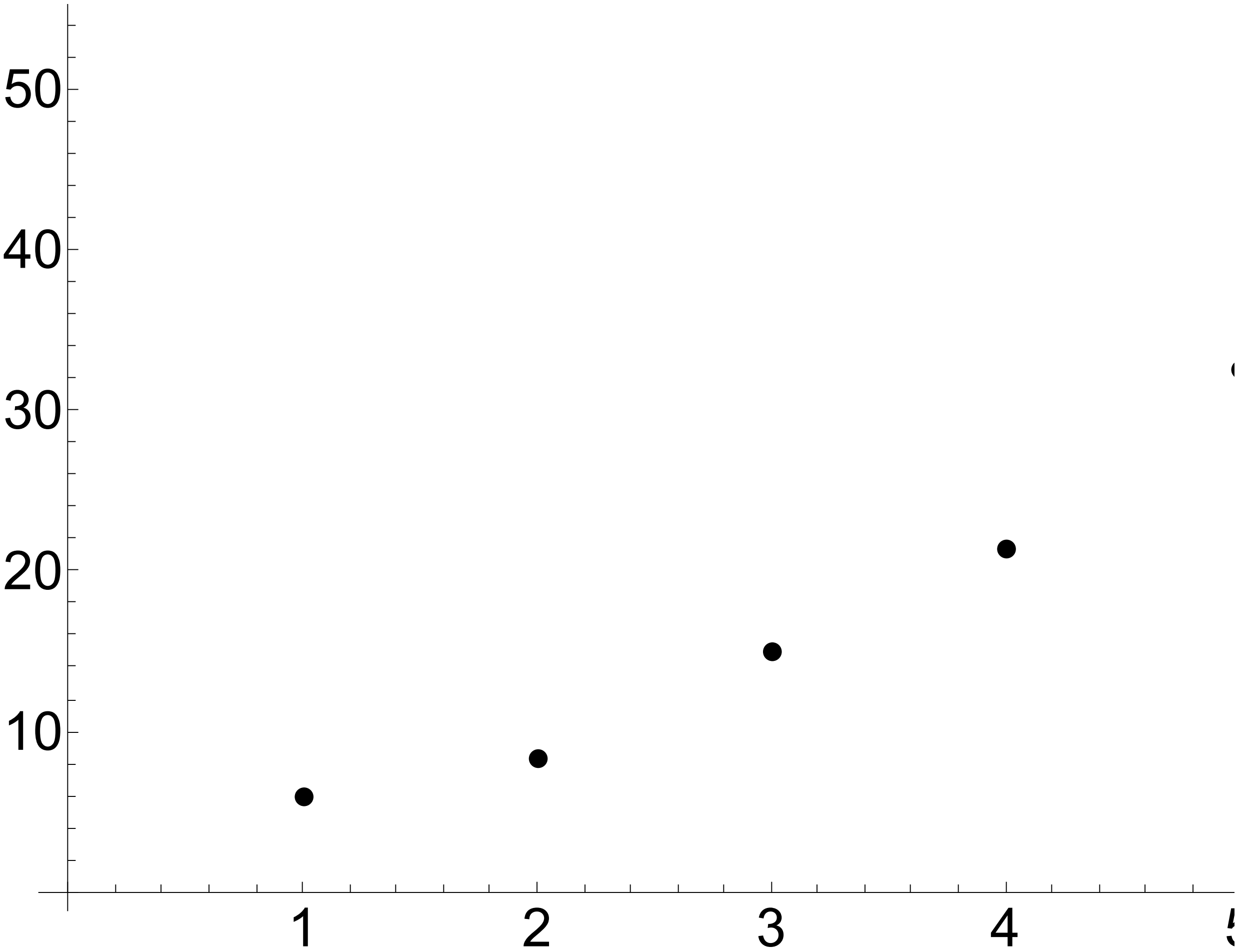

*In[•]:=*

```
ListPlot[OgmErrt, AxesStyle → Directive[Black, 28],
 PlotStyle → {Black, Thick}, ImageSize → 600, AspectRatio → 1]
```

*Out[•]=*

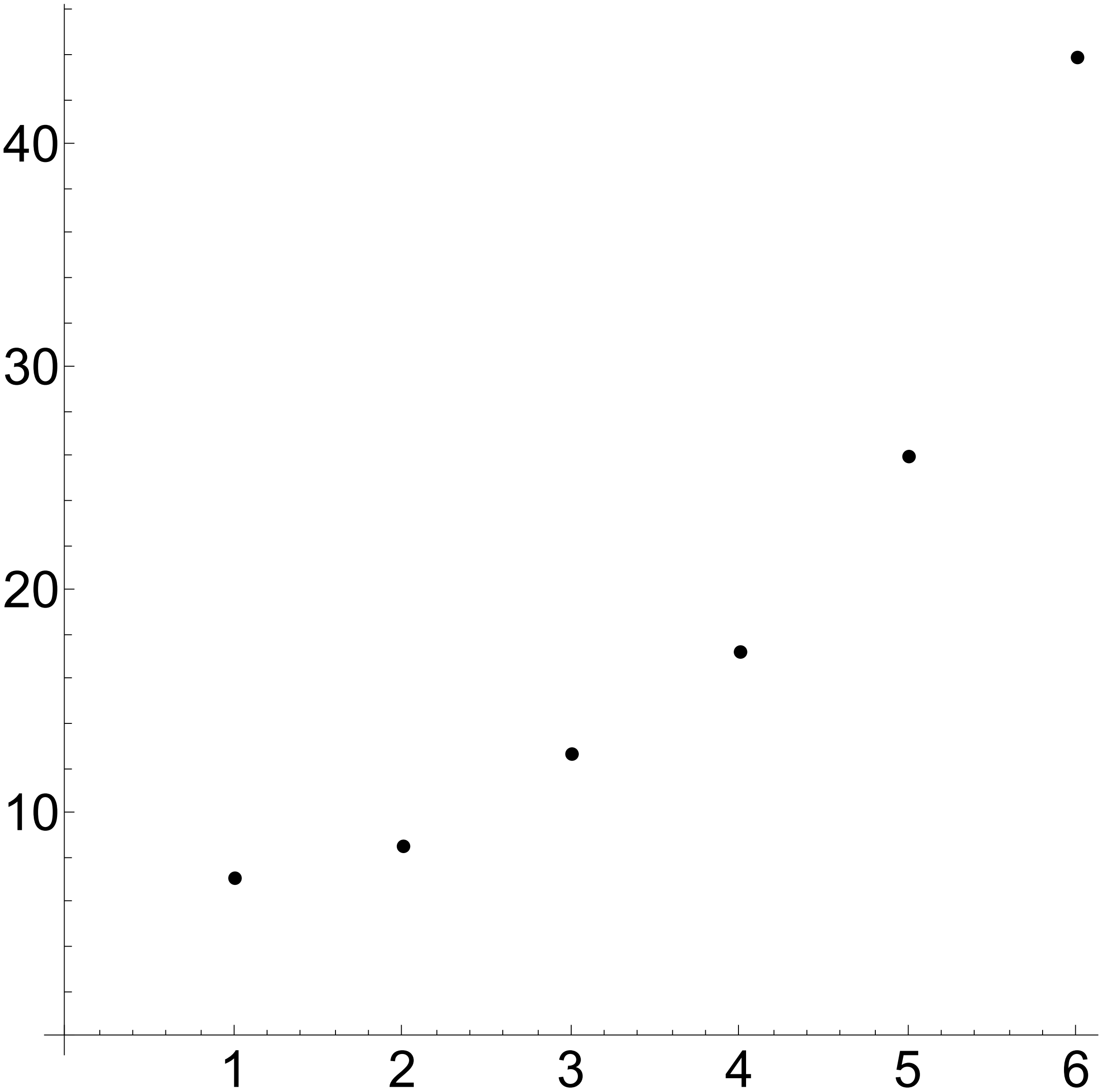

*In[•]:=*

```
ListPlot[RMSEUT, AxesStyle → Directive[Black, 28],
 PlotStyle → {Black, Thick}, ImageSize → 600, AspectRatio → 1]
```

*Out[•]=*

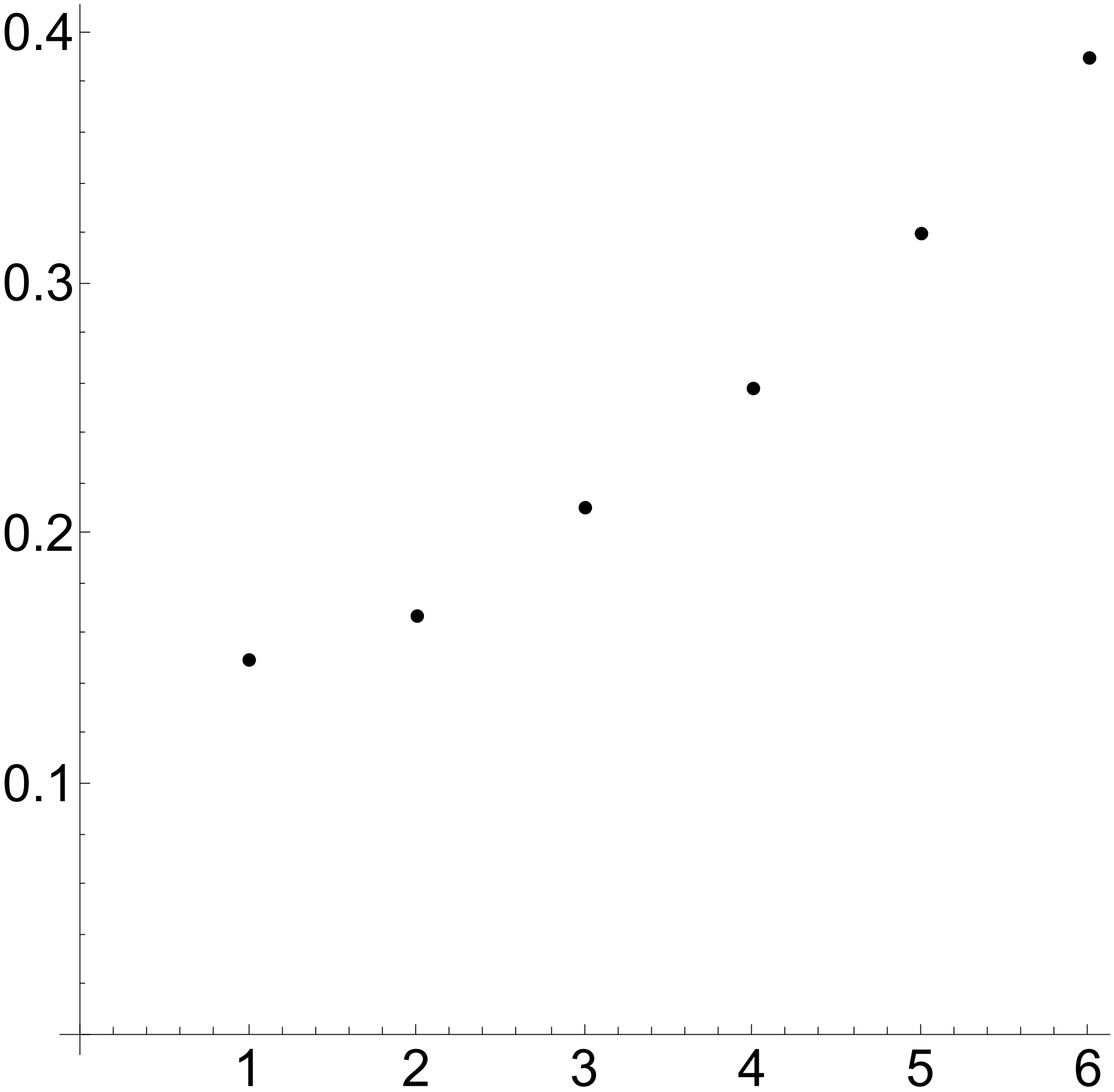

*In[•]:=*

```
ListPlot[Transpose[{100 NRMSEUT, gsuErrt}],
 AxesStyle → Directive[Black, 28], PlotStyle → {Black, Thick}]
```

*Out[•]=*

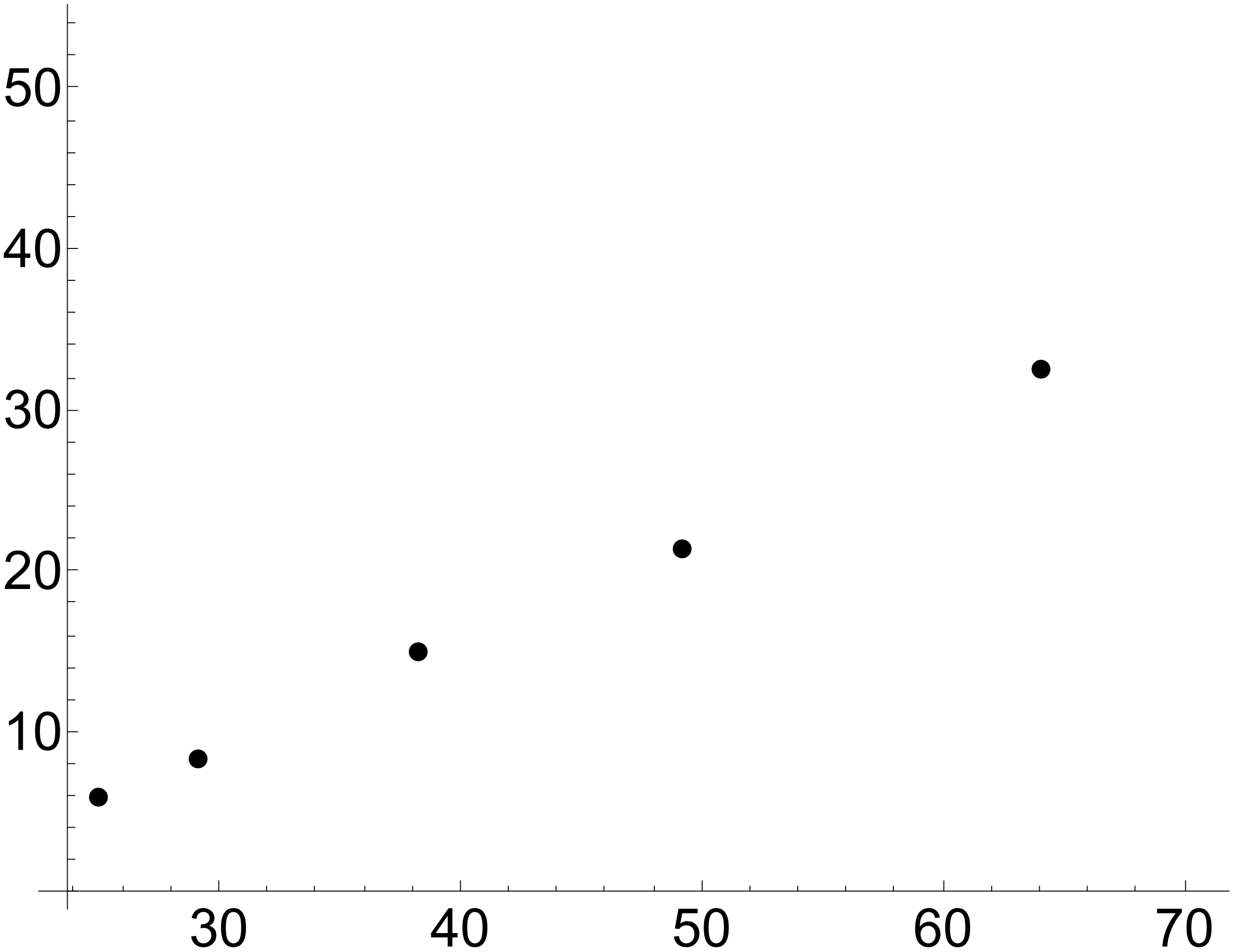
