## Supplementary material for "Ghosts in the machine: Shifting distributions of temperature and stomatal aperture manifest as artifactual behavior in leaf gas exchange variables": Notes S4

```
In[•]:= Remove["Global`*"]
```

Creates independent distributions of gs for upper and lower surface, with either both upper and lower surfaces aligned low to high (1) or lower surface high to low (0).

Models experiment where Anet in lower cuvette is zero, solves areole scale ci distribution with homogenous A through thickness, simultaneously solving for Ak from Farquhar model and avg areole ci, cik(L), and cl (ca in lower cuvette).

When doing gas ex for this experiment (lowA=0) what you see is A and ciu, so State 1 builds an ‘reference’ A/ci curve from the initial distribution.

### Specify distributions and alignment for all simulations

```
In[•]:= Dsu1 = 0.5 (PDF[NormalDistribution[.6, 0.15], x]) +
            0.5 (PDF[NormalDistribution[.6, 0.15], x]);
        Dsl1 = 0.5 (PDF[NormalDistribution[.6, 0.15], x]) +
            0.5 (PDF[NormalDistribution[.6, 0.15], x]);
```

```
In[•]:= Dsu2 = 0.5 (PDF[NormalDistribution[0.5, 0.15], x]) +
            0.5 (PDF[NormalDistribution[.65, 0.15], x]);
        Dsl2 = 0.5 (PDF[NormalDistribution[0.5, 0.15], x]) +
            0.5 (PDF[NormalDistribution[.65, 0.15], x]);
```

```
In[•]:= Dsu3 = 0.5 (PDF[NormalDistribution[.4 , 0.15], x]) +
            0.5 (PDF[NormalDistribution[.7, 0.15], x]);
        Dsl3 = 0.5 (PDF[NormalDistribution[.4 , 0.15], x]) +
            0.5 (PDF[NormalDistribution[.7, 0.15], x]);
```

```
In[•]:= Dsu4 = 0.5 (PDF[NormalDistribution[0.3, 0.1], x]) +
            0.5 (PDF[NormalDistribution[.75, 0.15], x]);
        Dsl4 = 0.5 (PDF[NormalDistribution[0.3, 0.1], x]) +
            0.5 (PDF[NormalDistribution[.75, 0.15], x]);
```

```
In[•]:= Dsu5 = 0.5 (PDF[NormalDistribution[0.2, 0.05], x]) +
            0.5 (PDF[NormalDistribution[.8, 0.15], x]);
        Dsl5 = 0.5 (PDF[NormalDistribution[0.2, 0.05], x]) +
            0.5 (PDF[NormalDistribution[.8, 0.15], x]);
```

```
In[•]:= Dsu6 = 0.5 (PDF[NormalDistribution[0.1, 0.03], x]) +
            0.5 (PDF[NormalDistribution[.85, 0.15], x]);
        Dsl6 = 0.5 (PDF[NormalDistribution[0.1, 0.03], x]) +
            0.5 (PDF[NormalDistribution[.85, 0.15], x]);

In[•]:= alignlist = {1, 1, 1, 1, 1, 1};

In[•]:= xrange = 1.6;
```

### Areole ci model: Dimensional parameters non-varying. Set giascref from state 1 that is carried across all states.

```
In[•]:= Anum = 100; (* Number of distinct areoles for discretization *)

In[•]:= L = 200 × 10^-6; (*  m leaf thickness cotton *)

In[•]:= τ = 1; (* tortuosity, path/length squared, max plausible? *)
        ϕ = 0.5 ; (* air fraction *)

In[•]:= cD = 40.2 * 2.5 × 10^-5 ;
        (* molar vol  air times diff water vapor scaled to co2, molar conductivity *)

In[•]:= (*cu= 400 *10^-6;  mol co2 /  mol air,
        actually is mole fraction not concentration  *)
        (*cl= 400 *10^-6;*)

In[•]:= Atot = 18 × 10^-6 ;(*umol m-2 s-1*)

In[•]:= Amin = 4 × 10^-6;

In[•]:= Amax = 36 × 10^-6;
```

In[•]:= $gias = 1 \Big/ \dfrac{\tau \, L}{\phi \; cD}$; (* mol/m2/s, all water conductances have this unit *)

```
In[•]:= γm = gias

Out[•]=
        2.5125

In[•]:= giasc = gias / 1.6; (* convert to co2 *)

In[•]:= giascRef;(* From State 1 Ogiasc reference state *)

In[•]:= gm = .2; (* 0.1 mol m-2 s-1*)
```

#### Farquhar model parameters and functions: these assume a leaf area basis

```
In[•]:= vcm = 100 × 10^-6 ;(* 125 base mol m-2 s-2 Vc max *)

In[•]:= Kc = 318 × 10^-6 ; (* 318 base Michaelis constant for co2, mol mol-1 *)

In[•]:= Ko = 0.471; (* Michaelis constant for o2, mol mol-1 *)

In[•]:= O2 = 0.21 ;(* mole fraction O2 *)

In[•]:= J = 300 × 10^-6; (* mol e- m-2 s-1*)

In[•]:= Rd = 0; (* dark respiration rate*)

In[•]:= calist = {50, 100, 150, 200, 250, 300, 350, 400, 450} 10^-6;
        (* mol fraction of co2: restricted to Range where Av applies *)

In[•]:= Γ = 40 × 10^-6; (* co2 compensation mole fraction without dark Rd*)
```

In[•]:= $Av = \dfrac{vcm\,(cc - \Gamma)}{Abs[cc] + Kc\left(1 + \frac{O2}{Ko}\right)} - Rd;$ (*c limited *)

In[•]:= $Aj = \dfrac{J\,(cc - \Gamma)}{4\,(Abs[cc] + 2\,\Gamma)} - Rd;$ (*c saturated EJ limited *)

#### Dummy variables for the surface conductances of an areole and comp specific A

```
In[•]:= gu;(* water units, converted to c unitsin solution,
        gs upper, scale to whole leaf when pasing to
         solution to match Farquhar model scale of vcmax: mol/m2/s *)

In[•]:= gl;(* water units, converted to c unitsin solution,
        gs upper, scale to whole leaf when pasing to
         solution to match Farquhar model scale of vcmax: mol/m2/s *)

In[•]:= A; (* scaled to whole leaf,
        so divide total across all areoles by num of areoles Anum.*)

In[•]:= cl;

In[•]:= cu;
```

#### Non-Dimensional parameters

In[•]:= $\Delta c = 1.6\,\dfrac{A\,\tau\,L}{\phi\; cD}\,;$ (* char mol frac diff, if all A diffused whole thickness. Small! *)

*In[•]:=*

$$cU = \frac{cu}{\Delta c};$$ (* upper cuvette co2 versus drop across leaf if all A diffused across whole leaf: say 400/40 umol *)

$$cL = \frac{cl}{\Delta c};$$

$$BU = \frac{gu\ \tau\ L}{\phi\ cD};$$ (*ratio of upper gs to g for ias, say 800 vs 500 mmol/m2/s *)

$$BL = \frac{gl\ \tau\ L}{\phi\ cD};$$

##### Dimensional Solution: CO2 concentration profile in mol/mol for an areole based on observed surface conductances and A

*In[•]:=*

$$a1 = BU\ \frac{BL\ BU\ cU + BU\ cU + BL\ cL - 0.5\ BL - 1}{(BL\ BU + BU + BL)} - BU\ cU;$$

*In[•]:=*

$$a2 = \frac{BU\ cU + BL\ cL - 0.5\ BL + BL\ BU\ cU - 1}{(BL\ BU + BU + BL)};$$

*In[•]:=*

$$c[gu\_, gl\_, A\_] := \text{Evaluate}\left[\Delta c \left(\frac{z\wedge 2}{2\ L\wedge 2} + a1\ \frac{z}{L} + a2\right)\right]$$

(* mol/mol CO2 *)

##### State colors for distributions plots

*In[•]:=*

```
clist = {Black, Blue, Green, Red, Orange, Magenta};
```

### 1. Create bimodal distribution of stomatal conductances as function of instances on y axis

##### Specify upper and lower gs distributions (normalized to leaf area), alignment (1,0), and # of areoles for discretization (Anum)

*In[•]:=*

```
State = 1;
align = alignlist〚State〛;
(* set alighment to 1 for upper low matched to lower low gs,
or 0 for upper low matched to lower high gs *)
(* number of areoles *)
```

*In[•]:=*

```
ToExpression["γu=" <> "Dsu" <> ToString[Evaluate[State]]]
```

*Out[•]=*

$$2.65962\, e^{-22.2222\,(-0.6+x)^2}$$

*In[•]:=*

```
ToExpression["γl=" <> "Dsl" <> ToString[Evaluate[State]]]
```

*Out[•]=*

$$2.65962\, e^{-22.2222\,(-0.6+x)^2}$$

#### Find normalization condition: Laisk eq 4 such that y axis is proportion of all stomata/leaf area characterized by that conductance value given by the x axis

*In[•]:=*

$$\text{norm} = \text{Re}\left[\int_0^\infty \gamma u \, dx\right]$$

*Out[•]=*

0.999968

*In[•]:=*

```
γun = γu / norm
```

*Out[•]=*

$$2.6597\, e^{-22.2222\,(-0.6+x)^2}$$

*In[•]:=*

$$\text{Re}\left[\int_0^\infty \gamma un \, dx\right]$$

*Out[•]=*

1.

*In[•]:=*

```
p = Plot[γun, {x, 0, xrange}, PlotRange → All, PlotStyle → {clist〚State〛, Thick}]
```

*Out[•]=*

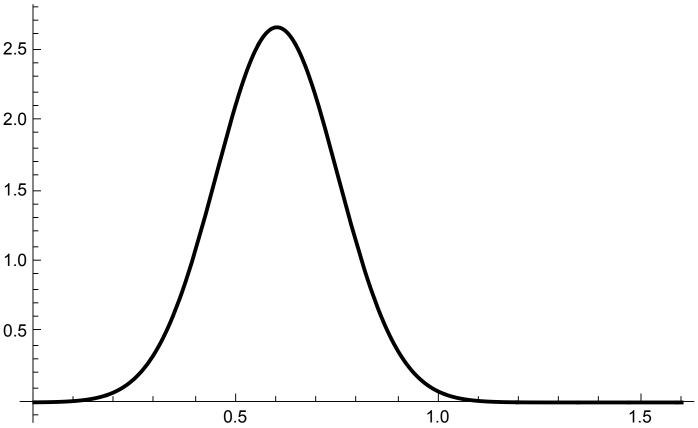


#### What is the mean values of this distribution of conductances?

*In[•]:=*

$$\text{gsu} = \text{Re}\left[\int_0^\infty \gamma un \; x \, dx\right]$$

*Out[•]=*

0.60002

#### Total Conductance two sides plus $\gamma$m (inert gas experiment): find apparent gias from inert gas experiment

##### Try to discretize gs; first find the bounding gs values from low to high that describe equal fractions of leaf area

*In[●]:=*

```
Clear[y]
```

*In[●]:=*

```
gint = Table[0, Anum];
```

*In[●]:=*

```
areole = Table[0, Anum];
```

*In[●]:=*

```
Do[sol = NSolve[∫_0^y γun ⅆx == i / Anum, y, Reals];
 areole〚i〛 = i / Anum - (i - 1) / Anum;
 y = y /. sol;
 gint〚i〛 = y〚1〛;
 Clear[y], {i, 1, Anum - 1}]
```

*In[●]:=*

```
SolL = NSolve[∫_0^y γun ⅆx == .99999, y, Reals]
```

*Out[●]=*

```
{{y → 1.23973}}
```

*In[●]:=*

```
yL = y /. SolL
```

*Out[●]=*

```
{1.23973}
```

*In[●]:=*

```
gint〚Anum〛 = yL〚1〛
```

*Out[●]=*

```
1.23973
```

##### Find the average value of gs for each of these intervals

*In[●]:=*

```
gdisc = Table[0, Length[gint]];
```

*In[●]:=*

```
gdisc〚1〛 = Re[∫_0^(gint〚1〛) γun x ⅆx]
```

*Out[●]=*

```
0.00201119
```

*In[●]:=*

```
Do[gdisc〚i〛 = Re[∫_(gint〚i-1〛)^(gint〚i〛) γun x ⅆx], {i, 2, Anum}]
```

##### gdisc are the average conductances for each equal area patch of areole (1/L): sum them up to find the global average (equal weights add to 1)

*In[•]:=* $\sum_{i=1}^{Anum} \text{gdisc}[[i]]$

*Out[•]=*

0.600007

---

#### Lower surface

##### Find normalization condition: Laisk eq 4 such that y axis is proportion of all stomata/leaf area characterized by that conductance value given by the x axis

*In[•]:=* $\text{norm} = \text{Re}\left[\int_0^\infty \gamma l \, dx\right]$

*Out[•]=*

0.999968

*In[•]:=* $\gamma ln = \gamma l / \text{norm}$

*Out[•]=*

$2.6597 \, e^{-22.2222 \, (-0.6+x)^2}$

*In[•]:=* $\text{Re}\left[\int_0^\infty \gamma ln \, dx\right]$

*Out[•]=*

1.

*In[•]:=*

```
pd = Plot[-γln, {x, 0, xrange}, PlotStyle → {clist〚State〛, Thick}, PlotRange → All]
```

*Out[•]=*

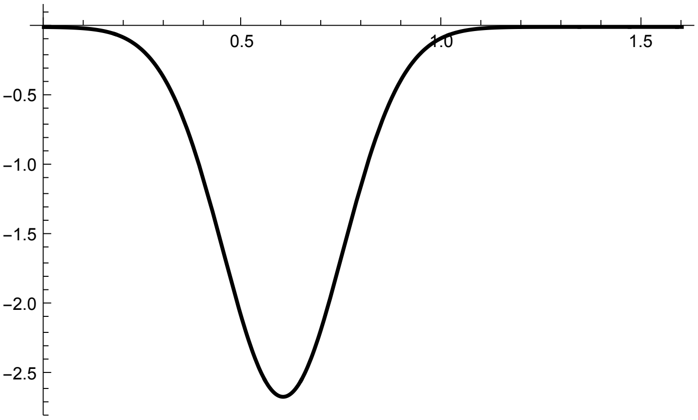

#### What is the mean values of this distribution of conductances?

*In[•]:=* $\text{gsl} = \text{Re}\left[\int_0^{\infty} \gamma\text{ln}\; x \, dx\right]$

*Out[•]=*

```
0.60002
```

#### Try to discretize gs; first find the bounding gs values from low to high that describe equal fractions of leaf area

*In[•]:=*

```
Clear[y]
```

*In[•]:=*

```
gintl = Table[0, Anum];
```

*In[•]:=*

```
areole = Table[0, Anum];
```

*In[•]:=* $\text{Do}\Big[\text{sol} = \text{NSolve}\left[\int_0^{y} \gamma\text{ln} \, dx == i / \text{Anum}, y, \text{Reals}\right];$

```
 areole〚i〛 = i / Anum - (i - 1) / Anum;
 y = y /. sol;
 gintl〚i〛 = y〚1〛;
 Clear[y], {i, 1, Anum - 1}]
```

*In[•]:=* $\text{SolL} = \text{NSolve}\left[\int_0^{y} \gamma\text{ln} \, dx == .99999, y, \text{Reals}\right]$

*Out[•]=*

```
{{y → 1.23973}}
```

*In[•]:=*

```
yL = y /. SolL
```

*Out[•]=*

```
{1.23973}
```

*In[•]:=*

```
gintl〚Anum〛 = yL〚1〛
```

*Out[•]=*

```
1.23973
```

#### Find the average value of gs for each of these intervals

*In[•]:=*

```
gdiscL = Table[0, Length[gint]];
```

*In[•]:=*

```
gdiscl = Table[0, Length[gint]];
```

*In[•]:=* $\text{gdiscL}[\![1]\!] = \text{Re}\left[\int_0^{\text{gintl}[\![1]\!]} \gamma\text{ln}\; x \, dx\right]$

*Out[•]=*

```
0.00201119
```

*In[•]:=* $\text{Do}\left[\text{gdiscL}[\![i]\!] = \text{Re}\left[\int_{\text{gintl}[\![i-1]\!]}^{\text{gintl}[\![i]\!]} \gamma\text{ln}\; x \, dx\right], \{i, 2, \text{Anum}\}\right]$

gdisc are the average conductances for each equal area patch of areole (1/L): sum them up to find the global average (equal weights add to 1)

*In[•]:=*
$$\sum_{i=1}^{\text{Anum}} \text{gdiscL}[\![i]\!]$$

*Out[•]=*

0.600007

Both gdisc gdiscL run low to high: To invert gdiscl for unaligned, or preserve order for aligned

*In[•]:=*
```
If[align ≠ 1, Do[gdiscl〚i + 1〛 = gdiscL〚Anum - i〛, {i, 0, Anum - 1}], gdiscl = gdiscL];
```

Find $\gamma$ta, the total true conductance of each areole as seen by an inert gas transiting across leaf

*In[•]:=*
```
γta = Table[0, Anum];
```

*In[•]:=*
$$\text{Do}\left[\gamma\text{ta}[\![i]\!] = \frac{1}{\frac{1}{\text{gdisc}[\![i]\!]} + \frac{\text{Anum}}{\gamma\text{m}} + \frac{1}{\text{gdiscl}[\![i]\!]}}, \{i, 1, \text{Anum}\}\right]$$

Sum total conductances of each areole in parallel across leaf to find total leaf conductance as for inert gas,
and also sum the stomatal (surface) conductances of each areole for each surface, and then use these to find the conventional Ohmic definition of whole leaf gm [1/gm=1/gt-1/gsu-1/gsl], gmd (as opposed to the true value, $\gamma$m):

*In[•]:=*
$$\gamma\text{td} = \sum_{i=1}^{\text{Anum}} \gamma\text{ta}[\![i]\!] ;$$

*In[•]:=*
$$\text{gsu} = \sum_{i=1}^{\text{Anum}} \text{gdisc}[\![i]\!] ;$$

*In[•]:=*
$$\text{gsl} = \sum_{i=1}^{\text{Anum}} \text{gdiscl}[\![i]\!] ;$$

*In[•]:=*
```
gst = 1 / (1 / gsu + 1 / gsl);
```

*In[•]:=*
$$\text{gmd} = \frac{1}{\frac{1}{\gamma\text{td}} - \frac{1}{\text{gsu}} - \frac{1}{\text{gsl}}} ;$$

Plot areole by areole conductances: upper, lower total (in parallel for CO2 uptake, not inert gas transport)

```
In[•]:= pu = ListPlot[Anum * gdisc, PlotStyle → clist〚State〛];

In[•]:= pl = ListPlot[Anum * gdiscl, PlotStyle → clist〚State〛];

In[•]:= gdiscT = Table[0, Anum];

In[•]:= Do[gdiscT〚i〛 = Anum (gdisc〚i〛 + gdiscl〚i〛), {i, 1, Anum}]

In[•]:= pT = ListPlot[gdiscT, PlotStyle → clist〚State〛];
```

Describe normalized dispersion of areole conductances around mean for each surface

```
In[•]:= sqergsu = Table[0, Anum];
        sqergsl = Table[0, Anum];

In[•]:= Do[sqergsu〚i〛 = (Anum gdisc〚i〛 - gsu)^2, {i, 1, Anum}]

In[•]:= Do[sqergsl〚i〛 = (Anum gdiscl〚i〛 - gsl)^2, {i, 1, Anum}]

In[•]:= RMSEU = Sqrt[Total[sqergsu] / Anum];

In[•]:= RMSEL = Sqrt[Total[sqergsl] / Anum];

In[•]:= NRMSEU = RMSEU / gsu;
        NRMSEL = RMSEL / gsl;
```

### Calculations of areole by areole A for Wong exp with net A from lower cuvette zero

As vcmax is scaled to whole leaf, need to solve each areole as if it were a whole leaf: gs is re-normalized to whole leaf by Anum, and when totaling Ak to find gas exchange observed value (whole leaf) divide total by Anum.

Two ways to solve:

1. For Wong exp, simultaneously fit co2 in lower cuvette ‘cl’ and all Ak subject to constraint that sum of all lower co2 fluxes “Alow’ is zero. Ak is areole assimilation, Alow and Ahigh are the co2 fluxes across lower and upper areole surfaces.
2. For cuvette with lower cl known.

Declare variables

```
In[•]:= Ak = Table[Symbol["A" <> ToString[i]], {i, Anum}];

In[•]:= Avk = Table[0, Length[Anum]];
```

*In[•]:=*

```
solk = Table[0, Anum];
ciUk = Table[0, Anum];
ciLk = Table[0, Anum];
AUk = Table[0, Anum];
ALk = Table[0, Anum];
At = Table[Atot, Length[Ak]];
Aktot = Table[0, Anum];
lowA = Table[0, Anum];
highA = Table[0, Anum];
avgc = Table[0, Anum];
cck = Table[0, Anum];
fc = Table[0, Anum];
sol = Table[0, Length[calist]]
```

*Out[•]=*

```
{0, 0, 0, 0, 0, 0, 0, 0, 0}
```

#### Create a table of areole solutions to be solved for individual Aks and cl given stomatal distributions and cu.

*In[•]:=*

```
Do[fc〚i〛 = c[Anum gdisc〚i〛, Anum gdiscl〚i〛, Ak〚i〛], {i, 1, Anum}]
(* At this point Ak is a list of variables A1,A2...A100 *)
```

*In[•]:=*

```
fc;
```

#### Find expressions from avg ci for cc,k to feed into Farquhar model to find areole specific A (Ak)

*In[•]:=*

$$\text{avgc} = \frac{1}{L} \int_0^L \text{fc} \, dz;$$

*In[•]:=*

```
cck = avgc - Ak / gm;
```

#### Find expressions for fluxes of $CO2$ from each areole as functions of Ak and cl

*In[•]:=*

$$\text{lowA} = -\frac{\phi \, \text{cD}}{1.6 \, \tau} \, \partial_z \, \text{fc} \; /. \; z \to L;$$

*In[•]:=*

$$\text{highA} = -\frac{\phi \, \text{cD}}{1.6 \, \tau} \, \partial_z \, \text{fc} \; /. \; z \to 0;$$

#### Find expressions for Farquhar model A for each areole Avk from avg ci expressions as functions of Ak and cl and start equation list with constraint all lower fluxes sum to zero

*In[•]:=*

```
Avk = Av /. cc → cck;
```

```
In[•]:= EQlist = Table[0, Anum + 1];

In[•]:= EQlist〚1〛 = Total[lowA] == 0;

In[•]:= EQlist;
```

Add equalities between Farquhar model total assimilation per areole ‘Avk’ and total flux across upper and lower surfaces ‘highA-lowA’ (note sign convention: lower out is positive)

```
In[•]:= Do[ EQlist〚i + 1〛 = Avk〚i〛 == highA〚i〛 - lowA〚i〛, {i, 1, Anum}]
        seeds = Table[0, Anum + 1];

In[•]:= seeds〚1〛 = Transpose[{cl, cu}];

In[•]:= Aseed = Transpose[{Ak, At}];

In[•]:= Do[seeds〚i + 1〛 = Aseed〚i〛, {i, 1, Anum}];
```

Find solution to system for areole specific Ak and cl by equating all lower fluxes to zero
Loop through all ca values for A/ci curve, setting cu to ca and then solving system and building table of solutions for each ca.

```
In[•]:= seeds;

In[•]:= Do[ca = calist〚j〛;
         EQlistcu = EQlist /. cu → calist〚j〛;
         seedscu = seeds /. cu → calist〚j〛;
         sol〚j〛 = FindRoot[EQlistcu, seedscu,  MaxIterations → 200], {j, 1, Length[calist]}]
```

Pull out particular solutions at ca=400 ‘calist[[8]]’ for all areole assimilation rates ‘Ak’ and and all areole ci gradients ‘fc.’

```
In[•]:= Aksol = Ak /. sol〚8〛 /. cu → calist〚8〛;

In[•]:= fcsol = fc /. sol〚8〛 /. cu → calist〚8〛;
```

Find upper and lower ci cl

```
In[•]:= ciUk = fcsol /. z → 0 /. cu → calist〚8〛;

In[•]:= ciLk = fcsol /. z → L /. cu → calist〚8〛;

In[•]:= clow = cl /. sol〚8〛 /. cu → calist〚8〛;

In[•]:= dcik = (ciUk - ciLk); (* dci for each areole *)
```

##### Find areole scale fluxes (pos is inward: sum for each leaf surface and add for total A) from cu=400 sol

```
In[•]:= Do[AUk〚i〛 = gdisc〚i〛/1.6 (cu - ciUk〚i〛), {i, 1, Anum}]

In[•]:= Do[ALk〚i〛 = gdiscl〚i〛/1.6 (clow - ciLk〚i〛), {i, 1, Anum}]

In[•]:= Do[Aktot〚i〛 = AUk〚i〛 + ALk〚i〛 /. cu → calist〚8〛, {i, 1, Anum}]
```

#### Check solution conserves CO2

##### Find average ci and cc in each individual areole

```
In[•]:= cikM = avgc /. sol〚8〛 /. cu → calist〚8〛;
        cckM = cikM - Aksol / gm;
```

##### Find A for each areole based on avg cc and Av Farquhar model (should match Ak as used avg cc to drive areole model)

```
In[•]:= AvkMcc = 10^6 Av /. cc → cckM /. cu → calist〚8〛; (* areole scale Farquhar model *)
```

##### Find totals at leaf level for different representations of total A

```
In[•]:= 10^6 Total[Aksol] / Anum (* Areole  solutions for Ak *)
Out[•]=
        24.6354

In[•]:= 10^6 Total[Aktot] (* Sum upper and lower CO2 fluxes for each areole *)
Out[•]=
        24.6354

In[•]:= Total[AvkMcc] / Anum
         (* Areole scale Farquahr model mean, should be exactly Aktot *)
Out[•]=
        24.6354

In[•]:= 10^6 Av /. cc → Total[cckM] / Anum
           (* Farquhar model inverted at leaf scale based on average areole mean ci *)
Out[•]=
        24.642
```

##### Check upper and lower individual areole fluxes of CO2: ‘LFA’ is total absolute fluxes from lower surface as index of how out of EQ ind areoles are.

*In[•]:=*

```
AUksol = Table[0, Anum];
ALksol = Table[0, Anum];
Do[AUksol〚i〛 = gdisc〚i〛/1.6 (cu - ciUk〚i〛) /. cu → calist〚8〛, {i, 1, Anum}];
Do[ALksol〚i〛 = gdiscl〚i〛/1.6 (clow - ciLk〚i〛), {i, 1, Anum}];
AUksol 10^6 Anum;
ALksol 10^6 Anum;
(AUksol + ALksol) 10^6 Anum;
Total[ALksol] (* Expected value zero *)
LFA = Total[Abs[ALksol]] 10^6
```

*Out[•]=*

$7.83505 \times 10^{-21}$

*Out[•]=*

1.96473

*In[•]:=*

```
LFAErr = 100 LFA / (Total[(AUksol + ALksol)] 10^6 )
```

*Out[•]=*

7.97521

---

#### Find Ohmic Equivalent terms as observed by gas exchange, or as corrected by giascref from prior experiment (O_Ref) or giascRef and walked up from CiL==CL (O_Cor).

#### Note that nice to show that 1D average Ohmic framework holds for calculations that involve avg c co2 concentrations, homogenous conductances (giasc, gm) even if A non-homogenous?

#### That is, if ciu=cu-A/gsu is broken and ciu not equal to

### mean areole ciu Mciuk, does Mciavg=Mciuk-AkGT/3 giasc? Or, does InvFM(MAk)=Mcck=Mciuk-MAk(1/(3 giasc)+1/gm)? In Words: Does inverse model of mean A give a cc equal to the mean cc across all areoles, and is this equal to the mean ciu across all areoles expected from the drop in Co2 from mean A and true gias,c and gm?

```
In[•]:= AkGT = Total[Aktot];
        (* Gas ex measures total CO2 flux into leaf: for some experiments lower
           is net zero aso thia represents total CO2 into upper surface *)
```

#### Ohmic model ci,u based on observed upper surface gx (AkGT, gsu)

```
In[•]:= Ocui = cu - 1.6 AkGT / gsu /. cu → calist〚8〛
Out[•]=
        0.000334306
```

#### Ohmic ci,l based on zero lower net flux

```
In[•]:= Ocli = clow ; (* Ohmic lower ci*)
```

#### Delta ci from Ohmic models

```
In[•]:= Odci = Ocui - Ocli; (*Ohmic delta ci through leaf*)
```

#### Find Ohmic gias in water units from Parkhurst model of ci with uptake from one surface

```
In[•]:= ORiasc = 2 Odci / AkGT (* Ohmic IAS Res to co2 based on Parkhurst idea that for
            homogeneous uptake through thickness avg co2 mol travels half distance *)
Out[•]=
        0.672543

In[•]:= Ogiasc = 1 / ORiasc (* compare to giasc *)
Out[•]=
        1.48689

In[•]:= ORias = ORiasc / 1.6 (* Ohmic IAS Res to H2O*)
Out[•]=
        0.42034
```

```
In[•]:= Ogias = 1 / ORias (* Ohmic gias for water, compare to gias *)
Out[•]=
        2.37903

In[•]:= Oavgci = Ocui - AkGT / (3 Ogiasc)
Out[•]=
        0.000328784
```

#### Ohmic average ci and cui computed using ‘true’ reference giasc

#### State 1 only: Set giascref value to current giasc

```
In[•]:= OgiascRef = If[State == 1, Ogiasc, OgiascRef] (* Set ref value for remaining sims *)
Out[•]=
        1.48689

In[•]:= OcuiCor = clow + AkGT / (2 OgiascRef)
            (* Ohmic upper ci 'corrected' for unsat with reference state Ogiasc *)
Out[•]=
        0.000334306

In[•]:= OavgciRef = Ocui - AkGT / (3 OgiascRef)
            (* Ohmic avg ci using a giascref measured in first state and assumed
              constant - but if mde this correction would also correct cui, as below *)
Out[•]=
        0.000328784

In[•]:= OavgciCor = OcuiCor - AkGT / (3 OgiascRef)
            (* Ohmic avg ci 'corrected' for unsat with reference state giasc *)
Out[•]=
        0.000328784
```

### Areole (true) ci measures and aggregates (mean across areoles ))

```
In[•]:= ciukM = Total[ciUk] / Anum;

In[•]:= cilkM = Total[ciLk] / Anum;

In[•]:= McckM = Total[cckM] / Anum ; (* mean of cc's across areoles *)

In[•]:= McikM = Total[cikM] / Anum; (* mean of average ci's across areoles *)

In[•]:= dcikM = Total[dcik] / Anum; (* average dci across all areoles *)

In[•]:= Mgmk = AkGT / (McikM - McckM)
Out[•]=
        0.2
```

In[•]:=
```
Mgiasck = AkGT / (3 (ciukM - McikM))
```

Out[•]=
```
1.57031
```

In[•]:=
```
MgmkErr = (gm - Mgmk) / gm;
MgiasckErr = (giasc - Mgiasck) / giasc;
```

#### Inverse modeling of Ohmic avg ci, ciu, cc from true FM fed A averaged across leaf surface and true gm, giasc compared to areole mean quantities: Expected to hold for all sims (Check) as products of areole specific properties with constants (gm, giasc) should be well-behaved.

In[•]:=
```
MccAv = cc /. FindRoot[AkGT == Av, {cc, McckM}]
```

Out[•]=
```
0.000203371
```

In[•]:=
```
MciAv = MccAv + AkGT / gm
```

Out[•]=
```
0.000326548
```

In[•]:=
```
MciAVErr = 100 (McikM - MciAv) / McikM
```

Out[•]=
```
0.0176218
```

In[•]:=
```
MciuAv = MciAv + AkGT / (3 giasc)
```

Out[•]=
```
0.000331777
```

In[•]:=
```
MciuAvErr = 100 (ciukM - MciuAv) / ciukM
```

Out[•]=
```
0.0173441
```

#### Ohmic gm inference based on current observed gias,c AkGT and inverted FM to get Ohmic cc (MccAv)

In[•]:=
```
Ogm = AkGT / (Oavgci - MccAv) (* Allows giasc to change in reponse to info about
   dci from zero net lower flux and so absorb error: expect compensates *)
```

Out[•]=
```
0.196435
```

#### Ohmic gm from Ocui and gias,c corrected back to ref state

In[•]:=
```
OgmRef = AkGT / (OavgciRef - MccAv) (* using ref state from
   first run should lead to large errors as distribution changes *)
```

Out[•]=
```
0.196435
```

#### Ohmic gm from cui walked up from cL and gias,c corrected back to ref state

*In[•]:=*

```
OgmCor = AkGT / (OavgciCor - MccAv)
```

*Out[•]=*

```
0.196435
```

#### Ohmic errors relative to true areole means: This comparison is valid if areole means behave well above

*In[•]:=*

```
ciAvgRefErr = 100 (MciAv - OavgciRef) / MciAv
   (* Percent error of average ci walked down from Ociu and ref giasc *)
```

*Out[•]=*

```
-0.684605
```

*In[•]:=*

```
ciAvgCorErr = 100 (MciAv - OavgciCor) / MciAv
   (* Percent error of average ci walked down from OciuCor and ref giasc *)
```

*Out[•]=*

```
-0.684605
```

*In[•]:=*

```
ciUErr = 100 (ciukM - Ocui) / ciukM
   (* Percent error of upper ci calculated gas ex vs true areole mean value *)
```

*Out[•]=*

```
-0.744767
```

*In[•]:=*

```
ciLErr = 100 (cilkM - Ocli) / cilkM
```

*Out[•]=*

```
-0.626968
```

*In[•]:=*

```
ciUCorErr =
 100 (ciukM - OcuiCor) / ciukM (* Error in ciu walked up from clow with giascref *)
```

*Out[•]=*

```
-0.744767
```

*In[•]:=*

```
gsuErr = 100 (gsu - (1.6 AkGT / (cu - MciuAv))) / gsu /.
  cu → calist〚8〛 (* Percent error in gsu relative to value that gives correct
    Fm expected value in OHmic calculation: gsu is true average for surface,
   but as it is variable at areole level and A is too so the ratio of the
    averages misbehaves. Suppressing as not sure makes sense to show? *)
```

*Out[•]=*

```
3.70691
```

*In[•]:=*

```
gsuCorErr =
 100 (gsu - (1.6 AkGT / (cu - OcuiCor))) / gsu /. cu → calist〚8〛 (*error in inferenece
    of gsu based on correcting from lower surface with ref giasc *)
```

*Out[•]=*

$3.7007 \times 10^{-14}$

```
In[•]:= NOdci = Odci / dcikM (* cui-clow relative to true mean areole dci *)
Out[•]=
        1.0561

In[•]:= OgmErr = 100 (gm - Ogm) / gm
Out[•]=
        1.78257

In[•]:= OgmRefErr = 100 (gm - OgmRef) / gm
Out[•]=
        1.78257

In[•]:= OgmCorErr = 100 (gm - OgmCor) / gm
Out[•]=
        1.78257

In[•]:= OgiascErr = 100 (giasc - Ogiasc) / giasc;
```

#### Plot A/ci results

```
In[•]:= fmcc = 10^-6 Table[10 i, {i, 1, 40}];

In[•]:= fmA = Av /. cc → fmcc;

In[•]:= fmAcc = Transpose[{fmcc, fmA}];
        fmAccP = ListPlot[fmAcc, PlotStyle → Black, Joined → True];
        (* True Farquhar model A/ci relation at areole scale *)

In[•]:= OciavgP = ListPlot[{{Oavgci, AkGT}}, PlotStyle → Purple]; (* find avg ci
         from PM and walking down from ciu using giasc from current state *)

In[•]:= OciavgPref = ListPlot[{{OavgciRef, AkGT}}, PlotStyle → Red];
        (* find avg ci from PM and walking down from ciu using
         a giascref from ref state and assuming does not change. *)

In[•]:= OavgciPCor = ListPlot[{{OavgciCor, AkGT}}, PlotStyle → Magenta];

In[•]:= OcuiCorP = ListPlot[{{OcuiCor, AkGT}}, PlotStyle → Orange];
        (* find ciu from PM and walking up from cil using giasc,ref from ref state. *)

In[•]:= OcuiP = ListPlot[{{Ocui, AkGT}}, PlotStyle → Blue]; (* gas x cui *)

In[•]:= McckMP = ListPlot[{{McckM, AkGT}}, PlotStyle → Green];
        (* Measured A vs actual mean areole average ci*)

In[•]:= MccAvP = ListPlot[{{MccAv, AkGT}}, PlotStyle → Black];
        (* Measured A vs FM Av inverse ci*)
```

*In[•]:=*

```
Show[MccAvP, McckMP]
```

*Out[•]=*

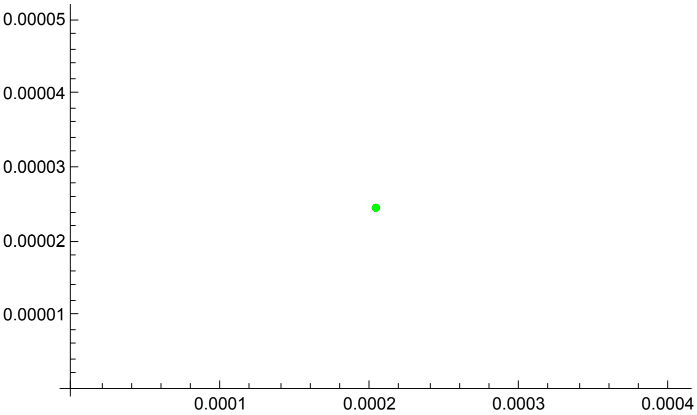


*In[•]:=*

```
Show[fmAccP, OciavgP, OciavgPref, OcuiCorP, OcuiP, OavgciPCor, MccAvP]
```

*Out[•]=*

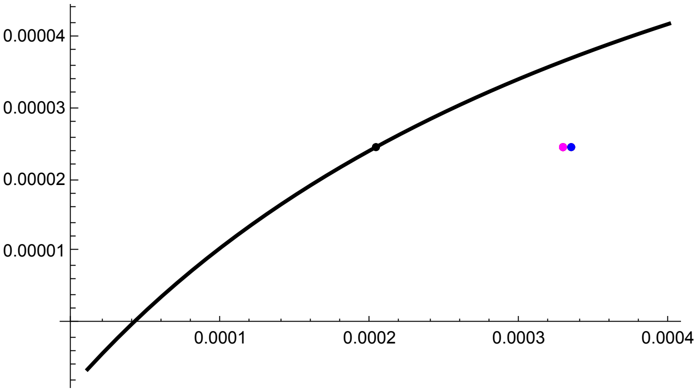


Scaled A/ci curves at areole scale: ‘acik’ is areole avg ci and A from solution so should follow FM; aciUk is ciU vs sum of upper and lower fluxes (should be equal to Aksol) but will show deviation from FM to extent lower fluxes non-zero.

*In[•]:=*

```
Acik = Transpose[{10^6 cikM, 10^6 Aksol}];
AciUk = Transpose[{10^6 ciUk, 10^6 Anum Aktot}];
AUciUk = Transpose[{10^6 ciUk, 10^6 Anum AUksol}];
```

*In[•]:=*

```
AcikP = ListPlot[Acik, PlotStyle → {Red, Thick}];
```

*In[•]:=*

```
AciUkP = ListPlot[AciUk, PlotStyle → {Blue, Thick}];
```

*In[•]:=*

```
AUciUkP = ListPlot[AUciUk, PlotStyle → {Magenta, Thick}];
```

*In[•]:=*

```
scfmAci = Transpose[{10^6 fmcc, 10^6 fmA}];
scfmAciP = ListPlot[scfmAci, PlotStyle → {Black, Thick}, Joined → True];
(* True Farquhar model A/ci relation at areole scale *)
```

In[•]:=

```
scOciavgPref = ListPlot[{{10^6 OavgciRef, 10^6 AkGT}},
   PlotStyle → Red, PlotMarkers → "OpenMarkers"]; (* find avg ci
 from PM and walking down from ciu using a giasc from ref state  *)
```

In[•]:=

```
scOcuiP = ListPlot[{{10^6 Ocui, 10^6 AkGT}},
   PlotStyle → Blue, PlotMarkers → "OpenMarkers"]; (* gas x cui *)
```

In[•]:=

```
Show[scfmAciP, AUciUkP, AciUkP, AcikP, scOcuiP,
 scOciavgPref, PlotRange → All, AxesOrigin → {0, 0},
 AxesStyle → Directive[Black, 28], ImageSize → 600, AspectRatio → 1]
```

Out[•]=

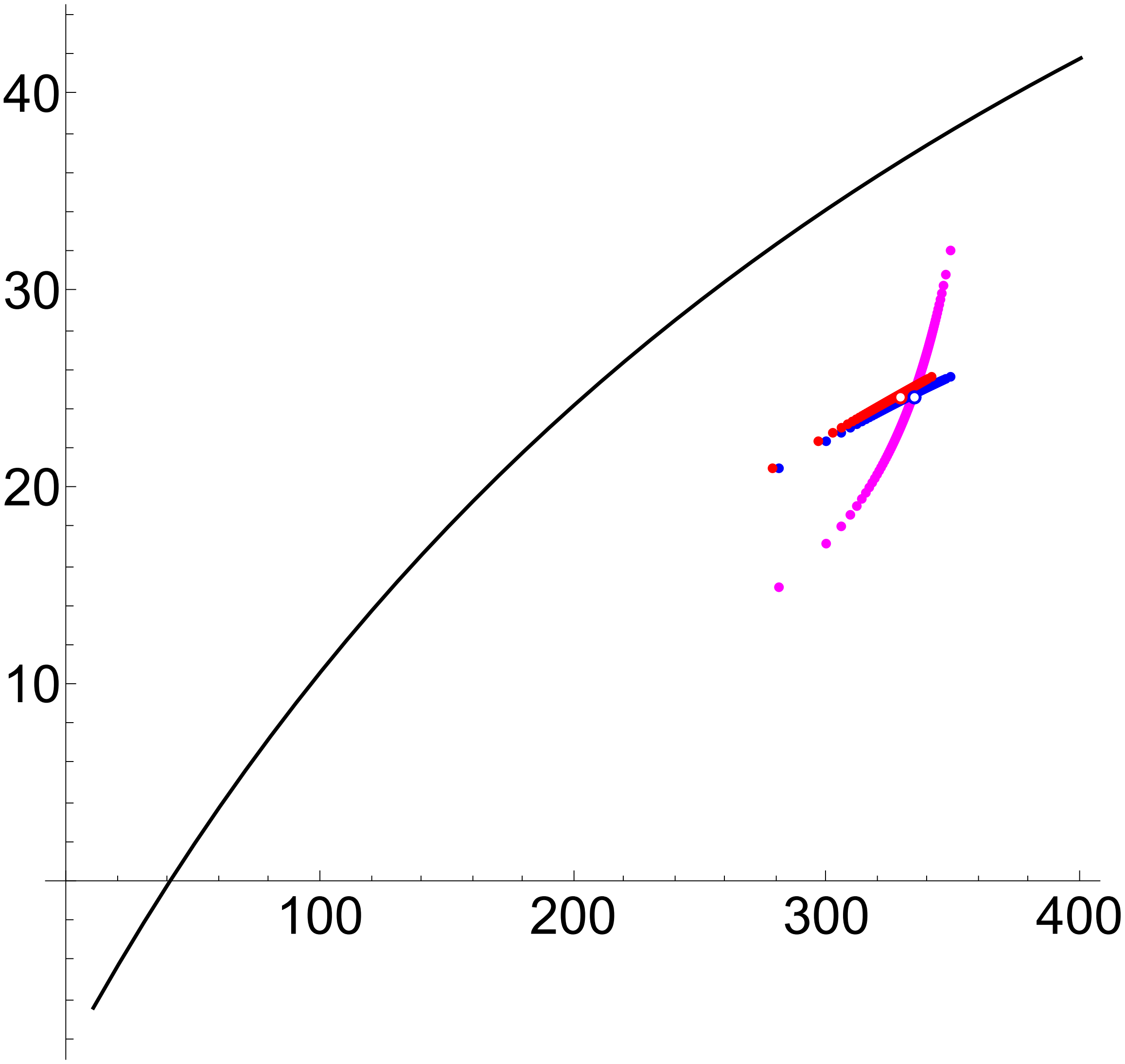


#### Build A Oci_avg curve from all solutions

In[•]:=

```
sol〚1〛;
```

```
In[•]:= AllOcui = Table[0, Length[calist]];
        AllOavgci = Table[0, Length[calist]];
        AllAkGT = Table[0, Length[calist]];
```

```
In[•]:= Do[ca = calist〚j〛;
         Aksol = Ak /. sol〚j〛 /. cu → calist〚j〛;
         fcsol = fc /. sol〚j〛 /. cu → calist〚j〛;
         ciUk = fcsol /. z → 0 /. cu → calist〚j〛;
         ciLk = fcsol /. z → L /. cu → calist〚j〛;
         clow = cl /. sol〚j〛 /. cu → calist〚j〛;
         AkGT = Total[Aksol] / Anum;
         Ocui = cu - 1.6 AkGT / gsu (* Ohmic upper ci*) /. cu → calist〚j〛;
         Oavgci = Ocui - AkGT / (3 Ogiasc);
         AllOcui〚j〛 = Ocui;
         AllOavgci〚j〛 = Oavgci;
         AllAkGT〚j〛 = AkGT;
         OAciu = Transpose[{AllOcui, AllAkGT}];
         OAciavg = Transpose[{AllOavgci, AllAkGT}], {j, 1, Length[calist]}]
```

```
In[•]:= OAciavgP = ListPlot[OAciavg, PlotStyle → Red, Joined → True];
        (* State 1 ref curve avg ci PM model and gasx cui *)
        OAciuP = ListPlot[OAciu, PlotStyle → Blue, Joined → True];
        (* State 1 ref curve gasx cui *)
```

Black line is Farquhar model and areole scale true relation, Red is gas ex A/ci based on Ohmic ci_avg using Ogiasc, Blue is Ohmic A/ciu.

```
In[•]:= Show[OAciuP, fmAccP, OAciavgP, PlotRange → All]
```

*Out[•]=*

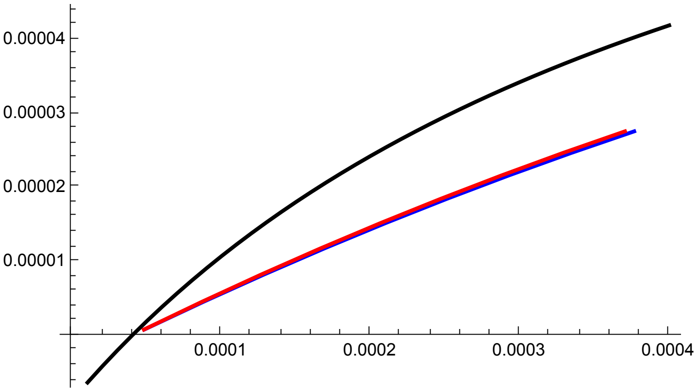


```
In[•]:= Egs = gsu;
```

#### Accumulate Plots: avgciAciP and ciAciP are state 1 ref curves

```
In[•]:= ToExpression["OAciavgP"<>ToString[Evaluate[State]]<>" = OAciavgP "];
(* Aci curve from state of choice RED *)
ToExpression["OAciuP"<>ToString[Evaluate[State]]<>" = OAciuP "];
(* Aciu curve from state of choice BLUE *)
ToExpression["fmAccP"<>ToString[Evaluate[State]]<>" = fmAccP "];
(* Aci curve Farquhar model for kth areole ci, BLACK *)
ToExpression["OciavgPref"<>ToString[Evaluate[State]]<>" = OciavgPref "];
(* Point data: A vs Ohmic(gas ex) avg ci calculated by Parkhurst
   model from Ocui and assuming giascref from state 1, RED *)
ToExpression["OciavgP"<>ToString[Evaluate[State]]<>" = OciavgP "];
(*Point data: A vs  Ohmic (gas ex) avg ci calculated
   by Parkhurst model all current state measurements, PURPLE *)
ToExpression["OavgciPCor"<>ToString[Evaluate[State]]<>" = OavgciPCor "];
(* Point data: A vs Ohmic(gas ex) avg ci calculated by Parkhurst
   model from OcuiCor and  giascref from state 1, MAGENTA *)
ToExpression["OcuiCorP"<>ToString[Evaluate[State]]<>" = OcuiCorP "]; (* Point
 data: A vs Ohmic (gas ex) upper  ci from giasc walking up from clow, Orange *)
ToExpression["OcuiP"<>ToString[Evaluate[State]]<>" = OcuiP "];
(*Point data: A vs  Ohmic (gas ex) upper  ci, BLUE *)
ToExpression["McckMP"<>ToString[Evaluate[State]]<>" = McckMP "];
(*Point data: A vs true mean areole avg ci, GREEN *)
ToExpression["MccAvP"<>ToString[Evaluate[State]]<>" = MccAvP "];
(*Point data: A vs FM Av inverse ci, BLACK *)
ToExpression["p"<>ToString[Evaluate[State]]<>" = p "];
(* Upper pdf distribution gs *)
ToExpression["pd"<>ToString[Evaluate[State]]<>" = pd "];
(* Lower pdf distribution gs *)
ToExpression["pu"<>ToString[Evaluate[State]]<>" = pu "];
(* Upper areole distribution gs *)
ToExpression["pl"<>ToString[Evaluate[State]]<>" = pl "];
(* Lower areole distribution gs *)
ToExpression["pT"<>ToString[Evaluate[State]]<>" = pT "];
(* Total areole distribution added in parallel gs
 for water loss CO2 gain  and not for inert gas transit *)
```

#### Accumulate Data

*In[●]:=*

```
ToExpression["gmd" <> ToString[Evaluate[State]] <> " = gmd "];
ToExpression["γtd" <> ToString[Evaluate[State]] <> " = γtd "];
ToExpression["Ogias" <> ToString[Evaluate[State]] <> " = Ogias "];
ToExpression["Ogiasc" <> ToString[Evaluate[State]] <> " = Ogiasc "];
ToExpression["OgiascErr" <> ToString[Evaluate[State]] <> " = OgiascErr "];
ToExpression["Odci" <> ToString[Evaluate[State]] <> " = Odci "];
ToExpression["gst" <> ToString[Evaluate[State]] <> " = gst "];
ToExpression["AkGT" <> ToString[Evaluate[State]] <> " = AkGT "];
ToExpression["Egs" <> ToString[Evaluate[State]] <> " = Egs "];
ToExpression["LFA" <> ToString[Evaluate[State]] <> " = LFA "];
ToExpression["LFAErr" <> ToString[Evaluate[State]] <> " = LFAErr "];
ToExpression["ciAvgRefErr" <> ToString[Evaluate[State]] <> " = ciAvgRefErr "];
ToExpression["ciAvgCorErr" <> ToString[Evaluate[State]] <> " = ciAvgCorErr "];
ToExpression["ciUErr" <> ToString[Evaluate[State]] <> " = ciUErr "];
ToExpression["ciLErr" <> ToString[Evaluate[State]] <> " = ciLErr "];
ToExpression["ciUCorErr" <> ToString[Evaluate[State]] <> " = ciUCorErr "];
ToExpression["gsuErr" <> ToString[Evaluate[State]] <> " = gsuErr "];
ToExpression["gsuCorErr" <> ToString[Evaluate[State]] <> " = gsuCorErr "];
ToExpression["NRMSEU" <> ToString[Evaluate[State]] <> " = NRMSEU "];
ToExpression["NRMSEL" <> ToString[Evaluate[State]] <> " = NRMSEL "];
ToExpression["RMSEU" <> ToString[Evaluate[State]] <> " = RMSEU "];
ToExpression["RMSEL" <> ToString[Evaluate[State]] <> " = RMSEL "];
ToExpression["NOdci" <> ToString[Evaluate[State]] <> " = NOdci "];
ToExpression["OgmErr" <> ToString[Evaluate[State]] <> " = OgmErr "];
ToExpression["OgmRefErr" <> ToString[Evaluate[State]] <> " = OgmRefErr "];
ToExpression["OgmCorErr" <> ToString[Evaluate[State]] <> " = OgmCorErr"];
ToExpression["MgmkErr" <> ToString[Evaluate[State]] <> " = MgmkErr "];
ToExpression["MgiasckErr" <> ToString[Evaluate[State]] <> " = MgiasckErr"];
```

### 2. Create bimodal distribution of stomatal conductances as function of instances on y axis

#### Specify upper and lower gs distributions (normalized to leaf area), alignment (1,0), and # of areoles for discretization (Anum)

*In[●]:=*

```
State = 2;
align = alignlist〚State〛;
(* set alighment to 1 for upper low matched to lower low gs,
or 0 for upper low matched to lower high gs *)
(* number of areoles *)
```

*In[●]:=*

```
ToExpression["γu=" <> "Dsu" <> ToString[Evaluate[State]]]
```

*Out[●]=*

$$1.32981\, e^{-22.2222\,(-0.65+x)^2} + 1.32981\, e^{-22.2222\,(-0.5+x)^2}$$

*In[●]:=*

```
ToExpression["γl=" <> "Dsl" <> ToString[Evaluate[State]]]
```

*Out[●]=*

$$1.32981\, e^{-22.2222\,(-0.65+x)^2} + 1.32981\, e^{-22.2222\,(-0.5+x)^2}$$

#### Find normalization condition: Laisk eq 4 such that y axis is proportion of all stomata/leaf area characterized by that conductance value given by the x axis

*In[●]:=*

$$\text{norm} = \text{Re}\left[\int_0^\infty \gamma u \, dx\right]$$

*Out[●]=*

0.999782

*In[●]:=*

```
γun = γu / norm
```

*Out[●]=*

$$1.00022 \left(1.32981\, e^{-22.2222\,(-0.65+x)^2} + 1.32981\, e^{-22.2222\,(-0.5+x)^2}\right)$$

*In[●]:=*

$$\text{Re}\left[\int_0^\infty \gamma un \, dx\right]$$

*Out[●]=*

1.

*In[•]:=*

```
p = Plot[γun, {x, 0, xrange}, PlotRange → All, PlotStyle → {clist〚State〛, Thick}]
```

*Out[•]=*

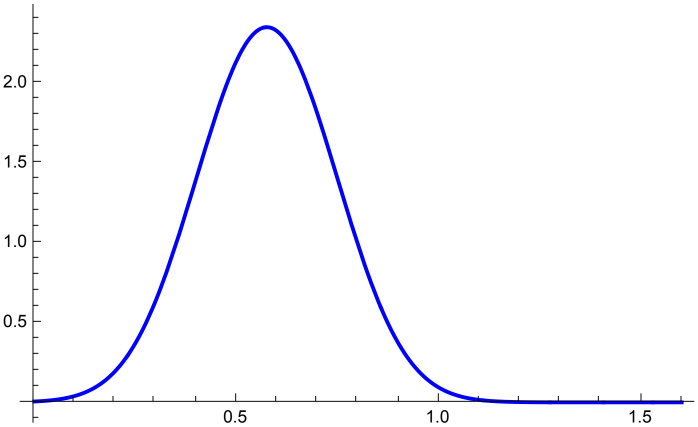


##### What is the mean values of this distribution of conductances?

*In[•]:=*

$$\text{gsu} = \text{Re}\left[\int_0^{\infty} \gamma\text{un}\; x \, dx\right]$$

*Out[•]=*

0.575134

#### Total Conductance two sides plus $\gamma$m (inert gas experiment): find apparent gias from inert gas experiment

##### Try to discretize gs; first find the bounding gs values from low to high that describe equal fractions of leaf area

*In[•]:=*

```
Clear[y]
```

*In[•]:=*

```
gint = Table[0, Anum];
```

*In[•]:=*

```
areole = Table[0, Anum];
```

*In[•]:=*

$$\text{Do}\Big[\text{sol} = \text{NSolve}\left[\int_0^{y} \gamma\text{un} \, dx == i / \text{Anum},\ y,\ \text{Reals}\right];$$

```
 areole〚i〛 = i / Anum - (i - 1) / Anum;
 y = y /. sol;
 gint〚i〛 = y〚1〛;
 Clear[y], {i, 1, Anum - 1}]
```

*In[•]:=*

$$\text{SolL} = \text{NSolve}\left[\int_0^{y} \gamma\text{un} \, dx == .99999,\ y,\ \text{Reals}\right]$$

*Out[•]=*

```
{{y → 1.26641}}
```

*In[•]:=*
```
yL = y /. SolL
```

*Out[•]=*
```
{1.26641}
```

*In[•]:=*
```
gint〚Anum〛 = yL〚1〛
```

*Out[•]=*
```
1.26641
```

##### Find the average value of gs for each of these intervals

*In[•]:=*
```
gdisc = Table[0, Length[gint]];
```

*In[•]:=*

$$\text{gdisc}[\![1]\!] = \text{Re}\left[\int_0^{\text{gint}[\![1]\!]} \gamma\text{un}\, x \, dx\right]$$

*Out[•]=*
```
0.00139561
```

*In[•]:=*

$$\text{Do}\left[\text{gdisc}[\![i]\!] = \text{Re}\left[\int_{\text{gint}[\![i-1]\!]}^{\text{gint}[\![i]\!]} \gamma\text{un}\, x \, dx\right], \{i, 2, \text{Anum}\}\right]$$

##### gdisc are the average conductances for each equal area patch of areole (1/L): sum them up to find the global average (equal weights add to 1)

*In[•]:=*

$$\sum_{i=1}^{\text{Anum}} \text{gdisc}[\![i]\!]$$

*Out[•]=*
```
0.575121
```

#### Lower surface

##### Find normalization condition: Laisk eq 4 such that y axis is proportion of all stomata/leaf area characterized by that conductance value given by the x axis

*In[•]:=*

$$\text{norm} = \text{Re}\left[\int_0^{\infty} \gamma\text{l} \, dx\right]$$

*Out[•]=*
```
0.999782
```

*In[•]:=*

$$\gamma\text{ln} = \gamma\text{l} / \text{norm}$$

*Out[•]=*

$$1.00022 \left(1.32981\, e^{-22.2222\,(-0.65+x)^2} + 1.32981\, e^{-22.2222\,(-0.5+x)^2}\right)$$

*In[•]:=* $\mathbf{Re}\left[\int_0^{\infty} \gamma ln \, dx\right]$

*Out[•]=*

1.

*In[•]:=*

```
pd = Plot[-γln, {x, 0, xrange}, PlotStyle → {clist〚State〛, Thick}, PlotRange → All]
```

*Out[•]=*

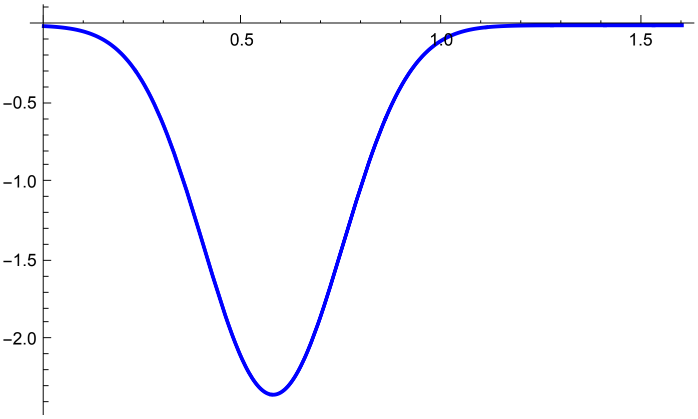


#### What is the mean values of this distribution of conductances?

*In[•]:=* $gsl = Re\left[\int_0^{\infty} \gamma ln \, x \, dx\right]$

*Out[•]=*

0.575134

#### Try to discretize gs; first find the bounding gs values from low to high that describe equal fractions of leaf area

*In[•]:=*

```
Clear[y]
```

*In[•]:=*

```
gintl = Table[0, Anum];
```

*In[•]:=*

```
areole = Table[0, Anum];
```

*In[•]:=* $Do\Big[sol = NSolve\left[\int_0^{y} \gamma ln \, dx == i / Anum, y, Reals\right];$

```
 areole〚i〛 = i / Anum - (i - 1) / Anum;
 y = y /. sol;
 gintl〚i〛 = y〚1〛;
 Clear[y], {i, 1, Anum - 1}]
```

*In[•]:=* $SolL = NSolve\left[\int_0^{y} \gamma ln \, dx == .99999, y, Reals\right]$

*Out[•]=*

{{y → 1.26641}}

```
In[•]:= yL = y /. SolL
Out[•]=
        {1.26641}

In[•]:= gintl〚Anum〛 = yL〚1〛
Out[•]=
        1.26641
```

#### Find the average value of gs for each of these intervals

```
In[•]:= gdiscL = Table[0, Length[gint]];

In[•]:= gdiscl = Table[0, Length[gint]];
```

In[•]:= $$\text{gdiscL}[\![1]\!] = \text{Re}\left[\int_{0}^{\text{gintl}[\![1]\!]} \gamma\text{ln}\ x \, dx\right]$$

Out[•]=

0.00139561

In[•]:= $$\text{Do}\left[\text{gdiscL}[\![i]\!] = \text{Re}\left[\int_{\text{gintl}[\![i-1]\!]}^{\text{gintl}[\![i]\!]} \gamma\text{ln}\ x \, dx\right], \{i, 2, \text{Anum}\}\right]$$

#### gdisc are the average conductances for each equal area patch of areole (1/L): sum them up to find the global average (equal weights add to 1)

In[•]:= $$\sum_{i=1}^{\text{Anum}} \text{gdiscL}[\![i]\!]$$

Out[•]=

0.575121

#### Both gdisc gdiscL run low to high: To invert gdiscl for unaligned, or preserve order for aligned

```
In[•]:= If[align ≠ 1, Do[gdiscl〚i + 1〛 = gdiscL〚Anum - i〛, {i, 0, Anum - 1}], gdiscl = gdiscL];
```

#### Find $\gamma$ta, the total true conductance of each areole as seen by an inert gas transiting across leaf

```
In[•]:= γta = Table[0, Anum];
```

In[•]:= $$\text{Do}\left[\gamma\text{ta}[\![i]\!] = \frac{1}{\frac{1}{\text{gdisc}[\![i]\!]} + \frac{\text{Anum}}{\gamma\text{m}} + \frac{1}{\text{gdiscl}[\![i]\!]}}, \{i, 1, \text{Anum}\}\right]$$

#### Sum total conductances of each areole in parallel across leaf to find total leaf conductance as for inert gas,<br>and also sum the stomatal (surface) conductances of each areole for each

surface, and then use these to find the conventional Ohmic definition of whole leaf gm [1/gm=1/gt-1/gsu-1/gsl], gmd (as opposed to the true value, γm):

*In[•]:=* $$\gamma td = \sum_{i=1}^{Anum} \gamma ta[\![i]\!] ;$$

*In[•]:=* $$gsu = \sum_{i=1}^{Anum} gdisc[\![i]\!] ;$$

*In[•]:=* $$gsl = \sum_{i=1}^{Anum} gdiscl[\![i]\!] ;$$

```
In[•]:= gst = 1 / (1 / gsu + 1 / gsl);
```

*In[•]:=* $$gmd = \frac{1}{\frac{1}{\gamma td} - \frac{1}{gsu} - \frac{1}{gsl}} ;$$

#### Plot areole by areole conductances: upper, lower total (in parallel for CO2 uptake, not inert gas transport)

```
In[•]:= pu = ListPlot[Anum * gdisc, PlotStyle → clist〚State〛];

In[•]:= pl = ListPlot[Anum * gdiscl, PlotStyle → clist〚State〛];

In[•]:= gdiscT = Table[0, Anum];

In[•]:= Do[gdiscT〚i〛 = Anum (gdisc〚i〛 + gdiscl〚i〛), {i, 1, Anum}]

In[•]:= pT = ListPlot[gdiscT, PlotStyle → clist〚State〛];
```

#### Describe normalized dispersion of areole conductances around mean for each surface

```
In[•]:= sqergsu = Table[0, Anum];
        sqergsl = Table[0, Anum];

In[•]:= Do[sqergsu〚i〛 = (Anum gdisc〚i〛 - gsu)^2, {i, 1, Anum}]

In[•]:= Do[sqergsl〚i〛 = (Anum gdiscl〚i〛 - gsl)^2, {i, 1, Anum}]

In[•]:= RMSEU = Sqrt[Total[sqergsu] / Anum];

In[•]:= RMSEL = Sqrt[Total[sqergsl] / Anum];

In[•]:= NRMSEU = RMSEU / gsu;
        NRMSEL = RMSEL / gsl;
```

### Calculations of areole by areole A for Wong exp with net A

### from lower cuvette zero

As vcmax is scaled to whole leaf, need to solve each areole as if it were a whole leaf: gs is re-normalized to whole leaf by Anum, and when totaling Ak to find gas exchange observed value (whole leaf) divide total by Anum.
Two ways to solve:
1. For Wong exp, simultaneously fit co2 in lower cuvette ‘cl’ and all Ak subject to constraint that sum of all lower co2 fluxes “Alow’ is zero. Ak is areole assimilation, Alow and Ahigh are the co2 fluxes across lower and upper areole surfaces.
2. For cuvette with lower cl known.

Declare variables

```
In[•]:= Ak = Table[Symbol["A" <> ToString[i]], {i, Anum}];

In[•]:= Avk = Table[0, Length[Anum]];

In[•]:= solk = Table[0, Anum];
        ciUk = Table[0, Anum];
        ciLk = Table[0, Anum];
        AUk = Table[0, Anum];
        ALk = Table[0, Anum];
        At = Table[Atot, Length[Ak]];
        Aktot = Table[0, Anum];
        lowA = Table[0, Anum];
        highA = Table[0, Anum];
        avgc = Table[0, Anum];
        cck = Table[0, Anum];
        fc = Table[0, Anum];
        sol = Table[0, Length[calist]]

Out[•]=
        {0, 0, 0, 0, 0, 0, 0, 0, 0}
```

Create a table of areole solutions to be solved for individual Aks and cl given stomatal distributions and cu.

```
In[•]:= Do[fc〚i〛 = c[Anum gdisc〚i〛, Anum gdiscl〚i〛, Ak〚i〛], {i, 1, Anum}]
        (* At this point Ak is a list of variables A1,A2...A100 *)

In[•]:= fc;
```

#### Find expressions from avg ci for cc,k to feed into Farquhar model to find areole specific A (Ak)

*In[•]:=* $\text{avgc} = \frac{1}{L} \int_0^L \text{fc} \, dz;$

```
In[•]:= cck = avgc - Ak / gm;
```

#### Find expressions for fluxes of CO2 from each areole as functions of Ak and cl

*In[•]:=* $\text{lowA} = -\frac{\phi \, \text{cD}}{1.6 \, \tau} \partial_z \, \text{fc} \; /. \; z \to L;$

*In[•]:=* $\text{highA} = -\frac{\phi \, \text{cD}}{1.6 \, \tau} \partial_z \, \text{fc} \; /. \; z \to 0;$

#### Find expressions for Farquhar model A for each areole Avk from avg ci expressions as functions of Ak and cl and start equation list with constraint all lower fluxes sum to zero

```
In[•]:= Avk = Av /. cc → cck;

In[•]:= EQlist = Table[0, Anum + 1];

In[•]:= EQlist〚1〛 = Total[lowA] == 0;

In[•]:= EQlist;
```

#### Add equalities between Farquhar model total assimilation per areole ‘Avk’ and total flux across upper and lower surfaces ‘highA-lowA’ (note sign convention: lower out is positive)

```
In[•]:= Do[ EQlist〚i + 1〛 = Avk〚i〛 == highA〚i〛 - lowA〚i〛, {i, 1, Anum}]
        seeds = Table[0, Anum + 1];

In[•]:= seeds〚1〛 = Transpose[{cl, cu}];

In[•]:= Aseed = Transpose[{Ak, At}];

In[•]:= Do[seeds〚i + 1〛 = Aseed〚i〛, {i, 1, Anum}];
```

#### Find solution to system for areole specific Ak and cl by equating all lower fluxes to zero<br>Loop through all ca values for A/ci curve, setting cu to ca and then solving system and building table of solutions for each ca.

```
In[•]:= seeds;
```

```
In[•]:= Do[ca = calist〚j〛;
         EQlistcu = EQlist /. cu → calist〚j〛;
         seedscu = seeds /. cu → calist〚j〛;
         sol〚j〛 = FindRoot[EQlistcu, seedscu, MaxIterations → 200], {j, 1, Length[calist]}]
```

##### Pull out particular solutions at ca=400 ‘calist[[8]]’ for all areole assimilation rates ‘Ak’ and and all areole ci gradients ‘fc.’

```
In[•]:= Aksol = Ak /. sol〚8〛 /. cu → calist〚8〛;

In[•]:= fcsol = fc /. sol〚8〛 /. cu → calist〚8〛;
```

##### Find upper and lower ci cl

```
In[•]:= ciUk = fcsol /. z → 0 /. cu → calist〚8〛;

In[•]:= ciLk = fcsol /. z → L /. cu → calist〚8〛;

In[•]:= clow = cl /. sol〚8〛 /. cu → calist〚8〛;

In[•]:= dcik = (ciUk - ciLk); (* dci for each areole *)
```

##### Find areole scale fluxes (pos is inward: sum for each leaf surface and add for total A) from cu=400 sol

```
In[•]:= Do[AUk〚i〛 = gdisc〚i〛/1.6 (cu - ciUk〚i〛), {i, 1, Anum}]

In[•]:= Do[ALk〚i〛 = gdiscl〚i〛/1.6 (clow - ciLk〚i〛), {i, 1, Anum}]

In[•]:= Do[Aktot〚i〛 = AUk〚i〛 + ALk〚i〛 /. cu → calist〚8〛, {i, 1, Anum}]
```

#### Check solution conserves $CO2$

##### Find average ci and cc in each individual areole

```
In[•]:= cikM = avgc /. sol〚8〛 /. cu → calist〚8〛;
        cckM = cikM - Aksol / gm;
```

##### Find A for each areole based on avg cc and Av Farquhar model (should match Ak as used avg cc to drive areole model)

```
In[•]:= AvkMcc = 10^6 Av /. cc → cckM /. cu → calist〚8〛; (* areole scale Farquhar model *)
```

##### Find totals at leaf level for different representations of total A

```
In[•]:= 10^6 Total[Aksol] / Anum (* Areole  solutions for Ak *)
Out[•]=
        24.3908

In[•]:= 10^6 Total[Aktot] (* Sum upper and lower CO2 fluxes for each areole *)
Out[•]=
        24.3908

In[•]:= Total[AvkMcc] / Anum
         (* Areole scale Farquahr model mean, should be exactly Aktot *)
Out[•]=
        24.3908

In[•]:= 10^6 Av /. cc → Total[cckM] / Anum
           (* Farquhar model inverted at leaf scale based on average areole mean ci *)
Out[•]=
        24.4026
```

##### Check upper and lower individual areole fluxes of CO2: ‘LFA’ is total absolute fluxes from lower surface as index of how out of EQ ind areoles are.

```
In[•]:= AUksol = Table[0, Anum];
        ALksol = Table[0, Anum];
        Do[AUksol〚i〛 = (gdisc〚i〛/1.6) (cu - ciUk〚i〛) /. cu → calist〚8〛, {i, 1, Anum}];
        Do[ALksol〚i〛 = (gdiscl〚i〛/1.6) (clow - ciLk〚i〛), {i, 1, Anum}];
        AUksol 10^6 Anum;
        ALksol 10^6 Anum;
        (AUksol + ALksol) 10^6 Anum;
        Total[ALksol] (* Expected value zero *)
        LFA = Total[Abs[ALksol]] 10^6
Out[•]=
        7.83505 × 10^-21
Out[•]=
        2.26428

In[•]:= LFAErr = 100 LFA / (Total[(AUksol + ALksol)] 10^6 )
Out[•]=
        9.28336
```

---

#### Find Ohmic Equivalent terms as observed by gas

exchange, or as corrected by giascref from prior experiment (O_Ref) or giascRef and walked up from CiL==CL (O_Cor).

Note that nice to show that 1D average Ohmic framework holds for calculations that involve avg c co2 concentrations, homogenous conductances (giasc, gm) even if A non-homogenous?

That is, if ciu=cu-A/gsu is broken and ciu not equal to mean areole ciu Mciuk, does Mciavg=Mciuk-AkGT/3 giasc? Or, does InvFM(MAk)=Mcck=Mciuk-MAk(1/(3 giasc)+1/gm)? In Words: Does inverse model of mean A give a cc equal to the mean cc across all areoles, and is this equal to the mean ciu across all areoles expected from the drop in Co2 from mean A and true gias,c and gm?

```
In[•]:= AkGT = Total[Aktot];
        (* Gas ex measures total CO2 flux into leaf: for some experiments lower
           is net zero aso thia represents total CO2 into upper surface *)
```

##### Ohmic model ci,u based on observed upper surface gx (AkGT, gsu)

```
In[•]:= Ocui = cu - 1.6 AkGT / gsu /. cu → calist〚8〛
Out[•]=
        0.000332144
```

##### Ohmic ci,l based on zero lower net flux

```
In[•]:= Ocli = clow ;(* Ohmic lower ci*)
```

#### Delta ci from Ohmic models

```
In[•]:= Odci = Ocui - Ocli; (*Ohmic delta ci through leaf*)
```

#### Find Ohmic gias in water units from Parkhurst model of ci with uptake from one surface

```
In[•]:= ORiasc = 2 Odci / AkGT (* Ohmic IAS Res to co2 based on Parkhurst idea that for
    homogeneous uptake through thickness avg co2 mol travels half distance *)
Out[•]=
0.685661

In[•]:= Ogiasc = 1 / ORiasc (* compare to giasc *)
Out[•]=
1.45845

In[•]:= ORias = ORiasc / 1.6 (* Ohmic IAS Res to H2O*)
Out[•]=
0.428538

In[•]:= Ogias = 1 / ORias (* Ohmic gias for water, compare to gias *)
Out[•]=
2.33352

In[•]:= Oavgci = Ocui - AkGT / (3 Ogiasc)
Out[•]=
0.00032657
```

#### Ohmic average ci and cui computed using ‘true’ reference giasc

#### State 1 only: Set giascref value to current giasc

```
In[•]:= OgiascRef = If[State == 1, Ogiasc, OgiascRef] (* Set ref value for remaining sims *)
Out[•]=
1.48689

In[•]:= OcuiCor = clow + AkGT / (2 OgiascRef)
   (* Ohmic upper ci 'corrected' for unsat with reference state Ogiasc *)
Out[•]=
0.000331984

In[•]:= OavgciRef = Ocui - AkGT / (3 OgiascRef) (* Ohmic avg ci
    using a giascref measured in first state and assumed constant *)
Out[•]=
0.000326676
```

```
In[•]:= OavgciCor = OcuiCor - AkGT / (3 OgiascRef)
            (* Ohmic avg ci 'corrected' for unsat with reference state giasc *)
Out[•]=
        0.000326516
```

#### Areole (true) ci measures and aggregates (mean across areoles ))

```
In[•]:= ciukM = Total[ciUk] / Anum;

In[•]:= cilkM = Total[ciLk] / Anum;

In[•]:= McckM = Total[cckM] / Anum ;(* mean of cc's across areoles *)

In[•]:= McikM = Total[cikM] / Anum; (* mean of average ci's across areoles *)

In[•]:= dcikM = Total[dcik] / Anum; (* average dci across all areoles *)

In[•]:= Mgmk = AkGT / (McikM - McckM)
Out[•]=
        0.2

In[•]:= Mgiasck = AkGT / (3 (ciukM - McikM))
Out[•]=
        1.57031

In[•]:= MgmkErr = (gm - Mgmk) / gm;
        MgiasckErr = (giasc - Mgiasck) / giasc;
```

##### Inverse modeling of Ohmic avg ci, ciu, cc from true FM fed A averaged across leaf surface and true gm, giasc compared to areole mean quantities:<br>Expected to hold for all sims (Check) as products of areole specific properties with constants (gm, giasc) should be well-behaved.

```
In[•]:= MccAv = cc /. FindRoot[AkGT == Av, {cc, McckM}]
Out[•]=
        0.000201225

In[•]:= MciAv = MccAv + AkGT / gm
Out[•]=
        0.000323179

In[•]:= MciAVErr = 100 (McikM - MciAv) / McikM
Out[•]=
        0.0318696

In[•]:= MciuAv = MciAv + AkGT / (3 giasc)
Out[•]=
        0.000328356
```

*In[•]:=*
```
MciuAvErr = 100 (ciukM - MciuAv) / ciukM
```
*Out[•]=*
```
0.0313672
```

#### Ohmic gm inference based on current observed gias,c AkGT and inverted FM to get Ohmic cc (MccAv)

*In[•]:=*
```
Ogm = AkGT / (Oavgci - MccAv) (* Allows giasc to change in reponse to info about
   dci from zero net lower flux and so absorb error: expect compensates *)
```
*Out[•]=*
```
0.19459
```

#### Ohmic gm from Ocui and gias,c corrected back to ref state

*In[•]:=*
```
OgmRef = AkGT / (OavgciRef - MccAv) (* using ref state from
   first run should lead to large errors as distribution changes *)
```
*Out[•]=*
```
0.194424
```

#### Ohmic gm from cui walked up from cL and gias,c corrected back to ref state

*In[•]:=*
```
OgmCor = AkGT / (OavgciCor - MccAv)
```
*Out[•]=*
```
0.194673
```

#### Ohmic errors relative to true areole means: This comparison is valid if areole means behave well above

*In[•]:=*
```
ciAvgRefErr = 100 (MciAv - OavgciRef) / MciAv
   (* Percent error of average ci walked down from Ociu and ref giasc *)
```
*Out[•]=*
```
-1.08218
```

*In[•]:=*
```
ciAvgCorErr = 100 (MciAv - OavgciCor) / MciAv
   (* Percent error of average ci walked down from OciuCor and ref giasc *)
```
*Out[•]=*
```
-1.03268
```

*In[•]:=*
```
ciUErr =  100 (ciukM - Ocui) / ciukM
   (* Percent error of upper ci calculated gas ex vs true areole mean value *)
```
*Out[•]=*
```
-1.12185
```

*In[•]:=*
```
ciLErr = 100 (cilkM - Ocli) / cilkM
```
*Out[•]=*
```
-0.963273
```

```
In[•]:= ciUCorErr =
          100 (ciukM - OcuiCor) / ciukM (* Error in ciu walked up from clow with giascref *)
Out[•]=
        -1.07315

In[•]:= gsuErr = 100 (gsu - (1.6 AkGT / (cu - MciuAv))) / gsu /.
          cu → calist〚8〛 (* Percent error in gsu relative to value that gives correct
            Fm expected value in OHmic calculation: gsu is true average for surface,
           but as it is variable at areole level and A is too so the ratio of the
            averages misbehaves. Suppressing as not sure makes sense to show? *)
Out[•]=
        5.28709

In[•]:= gsuCorErr =
          100 (gsu - (1.6 AkGT / (cu - OcuiCor))) / gsu /. cu → calist〚8〛 (*error in inferenece
            of gsu based on correcting from lower surface with ref giasc *)
Out[•]=
        0.235193

In[•]:= NOdci = Odci / dcikM (* cui-clow relative to true mean areole dci *)
Out[•]=
        1.0767

In[•]:= OgmErr = 100 (gm - Ogm) / gm
Out[•]=
        2.70513

In[•]:= OgmRefErr = 100 (gm - OgmRef) / gm
Out[•]=
        2.78784

In[•]:= OgmCorErr = 100 (gm - OgmCor) / gm
Out[•]=
        2.66373

In[•]:= OgiascErr = 100 (giasc - Ogiasc) / giasc;
```

#### Plot A/ci results

```
In[•]:= fmcc = 10^-6 Table[10 i, {i, 1, 40}];

In[•]:= fmA = Av /. cc → fmcc;

In[•]:= fmAcc = Transpose[{fmcc, fmA}];
        fmAccP = ListPlot[fmAcc, PlotStyle → Black, Joined → True];
        (* True Farquhar model A/ci relation at areole scale *)

In[•]:= OciavgP = ListPlot[{{Oavgci, AkGT}}, PlotStyle → Purple]; (* find avg ci
          from PM and walking down from ciu using giasc from current state *)
```

*In[•]:=*
```
OciavgPref = ListPlot[{{OavgciRef, AkGT}}, PlotStyle → Red];
(* find avg ci from PM and walking down from ciu using
 a giascref from ref state and assuming does not change. *)
```

*In[•]:=*
```
OavgciPCor = ListPlot[{{OavgciCor, AkGT}}, PlotStyle → Magenta];
```

*In[•]:=*
```
OcuiCorP = ListPlot[{{OcuiCor, AkGT}}, PlotStyle → Orange];
(* find ciu from PM and walking up from cil using giasc,ref from ref state. *)
```

*In[•]:=*
```
OcuiP = ListPlot[{{Ocui, AkGT}}, PlotStyle → Blue]; (* gas x cui *)
```

*In[•]:=*
```
McckMP = ListPlot[{{McckM, AkGT}}, PlotStyle → Green];
(* Measured A vs actual mean areole average ci*)
```

*In[•]:=*
```
MccAvP = ListPlot[{{MccAv, AkGT}}, PlotStyle → Black];
(* Measured A vs FM Av inverse ci*)
```

*In[•]:=*
```
Show[MccAvP, McckMP]
```

*Out[•]=*

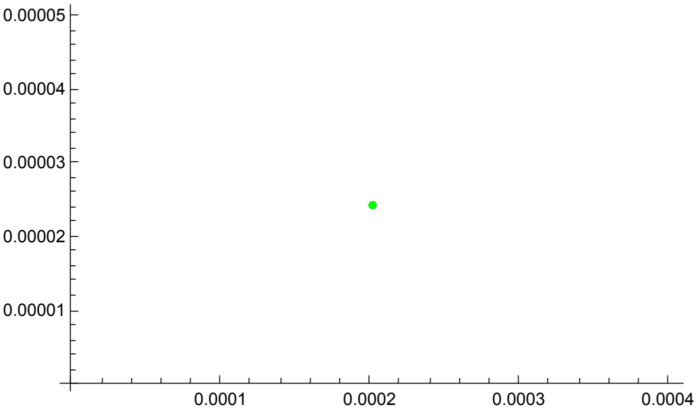


*In[•]:=*
```
Show[fmAccP, OciavgP, OciavgPref, OcuiCorP, OcuiP, OavgciPCor, MccAvP]
```

*Out[•]=*

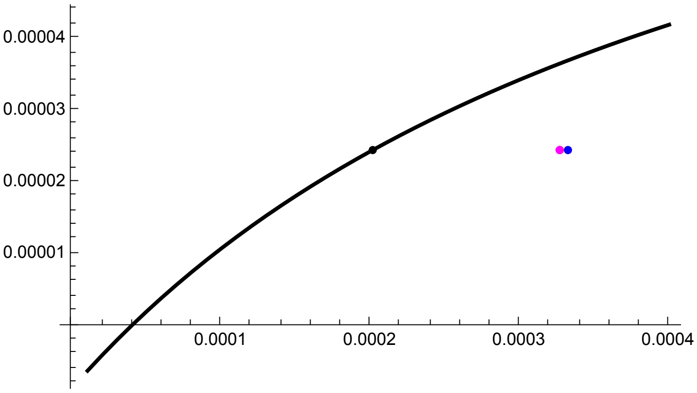

##### Scaled A/ci curves at areole scale: ‘acik’ is areole avg ci and A from solution so should follow FM; aciUk is ciU vs sum of upper and lower fluxes (should be equal to Aksol) but will show deviation from FM to extent lower fluxes non-zero.

```
In[•]:= Acik = Transpose[{10^6 cikM, 10^6 Aksol}];
        AciUk = Transpose[{10^6 ciUk, 10^6 Anum Aktot}];
        AUciUk = Transpose[{10^6 ciUk, 10^6 Anum AUksol}];

In[•]:= AcikP = ListPlot[Acik, PlotStyle → {Red, Thick}];

In[•]:= AciUkP = ListPlot[AciUk, PlotStyle → {Blue, Thick}];

In[•]:= AUciUkP = ListPlot[AUciUk,  PlotStyle → {Magenta, Thick}];

In[•]:= scfmAci = Transpose[{10^6 fmcc, 10^6 fmA}];
        scfmAciP = ListPlot[scfmAci, PlotStyle → {Black, Thick}, Joined → True];
        (* True Farquhar model A/ci relation at areole scale *)

In[•]:= scOciavgPref = ListPlot[{{10^6 OavgciRef, 10^6 AkGT}},
           PlotStyle → Red, PlotMarkers → "OpenMarkers"]; (* find avg ci
         from PM and walking down from ciu using a giasc from ref state  *)

In[•]:= scOcuiP = ListPlot[{{10^6 Ocui, 10^6 AkGT}},
           PlotStyle → Blue, PlotMarkers → "OpenMarkers"]; (* gas x cui *)
```

*In[•]:=*

```
Show[scfmAciP, AUciUkP, AciUkP, AcikP, scOcuiP,
 scOciavgPref, PlotRange → All, AxesOrigin → {0, 0},
 AxesStyle → Directive[Black, 28], ImageSize → 600, AspectRatio → 1]
```

*Out[•]=*

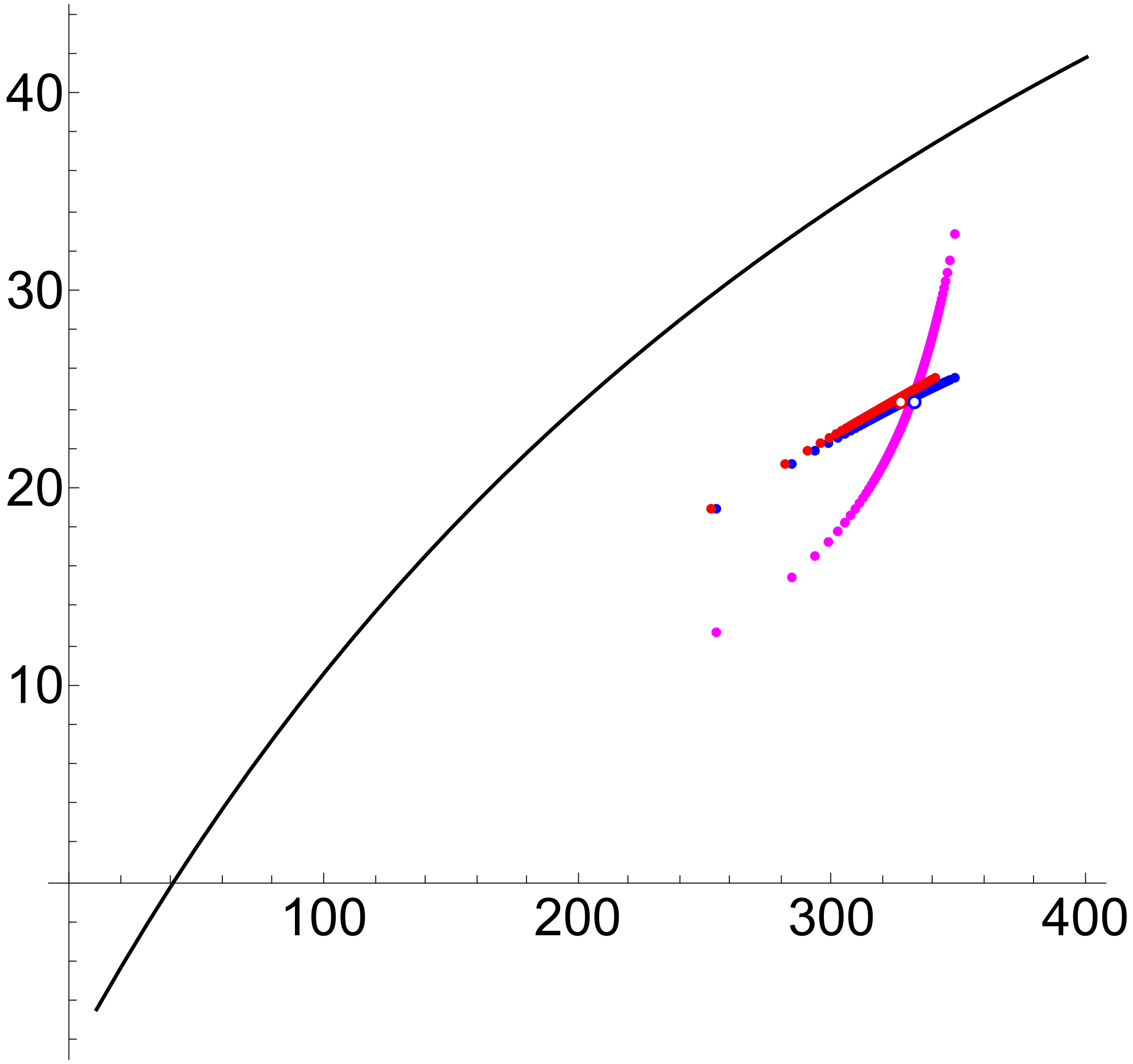


#### Build A Oci_avg curve from all solutions

*In[•]:=*

```
sol〚1〛;
```

*In[•]:=*

```
AllOcui = Table[0, Length[calist]];
AllOavgci = Table[0, Length[calist]];
AllAkGT = Table[0, Length[calist]];
```

In[•]:=

```
Do[ca = calist〚j〛;
 Aksol = Ak /. sol〚j〛 /. cu → calist〚j〛;
 fcsol = fc /. sol〚j〛 /. cu → calist〚j〛;
 ciUk = fcsol /. z → 0 /. cu → calist〚j〛;
 ciLk = fcsol /. z → L /. cu → calist〚j〛;
 clow = cl /. sol〚j〛 /. cu → calist〚j〛;
 AkGT = Total[Aksol] / Anum;
 Ocui = cu - 1.6 AkGT / gsu (* Ohmic upper ci*) /. cu → calist〚j〛;
 Oavgci = Ocui - AkGT / (3 Ogiasc);
 AllOcui〚j〛 = Ocui;
 AllOavgci〚j〛 = Oavgci;
 AllAkGT〚j〛 = AkGT;
 OAciu = Transpose[{AllOcui, AllAkGT}];
 OAciavg = Transpose[{AllOavgci, AllAkGT}], {j, 1, Length[calist]}]
```

In[•]:=

```
OAciavgP = ListPlot[OAciavg, PlotStyle → Red, Joined → True];
(* State 1 ref curve avg ci PM model and gasx cui *)
OAciuP = ListPlot[OAciu, PlotStyle → Blue, Joined → True];
(* State 1 ref curve gasx cui *)
```

Black line is Farquhar model and areole scale true relation, Red is gas ex A/ci based on Ohmic ci_avg using Ogiasc, Blue is Ohmic A/ciu.

In[•]:=

```
Show[OAciuP, fmAccP, OAciavgP, PlotRange → All]
```

Out[•]=

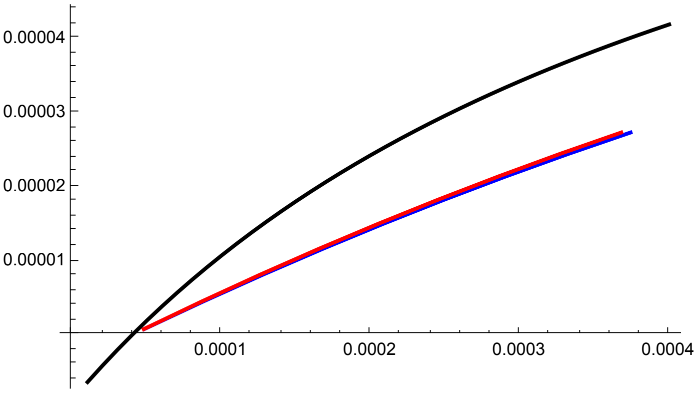


In[•]:=

```
Egs = gsu;
```

#### Accumulate Plots: avgciAciP and ciAciP are state 1 ref curves

*In[•]:=*

```
ToExpression["OAciavgP" <> ToString[Evaluate[State]] <> " = OAciavgP "];
(* Aci curve from state of choice RED *)
ToExpression["OAciuP" <> ToString[Evaluate[State]] <> " = OAciuP "];
(* Aciu curve from state of choice BLUE *)
ToExpression["fmAccP" <> ToString[Evaluate[State]] <> " = fmAccP "];
(* Aci curve Farquhar model for kth areole ci, BLACK *)
ToExpression["OciavgPref" <> ToString[Evaluate[State]] <> " = OciavgPref "];
(* Point data: A vs Ohmic(gas ex) avg ci calculated by Parkhurst
   model from Ocui and assuming giascref from state 1, RED *)
ToExpression["OciavgP" <> ToString[Evaluate[State]] <> " = OciavgP "];
(*Point data: A vs  Ohmic (gas ex) avg ci calculated
   by Parkhurst model all current state measurements, PURPLE *)
ToExpression["OavgciPCor" <> ToString[Evaluate[State]] <> " = OavgciPCor "];
(* Point data: A vs Ohmic(gas ex) avg ci calculated by Parkhurst
   model from OcuiCor and  giascref from state 1, MAGENTA *)
ToExpression["OcuiCorP" <> ToString[Evaluate[State]] <> " = OcuiCorP "]; (* Point
 data: A vs Ohmic (gas ex) upper  ci from giasc walking up from clow, Orange *)
ToExpression["OcuiP" <> ToString[Evaluate[State]] <> " = OcuiP "];
(*Point data: A vs  Ohmic (gas ex) upper  ci, BLUE *)
ToExpression["McckMP" <> ToString[Evaluate[State]] <> " = McckMP "];
(*Point data: A vs true mean areole avg ci, GREEN *)
ToExpression["MccAvP" <> ToString[Evaluate[State]] <> " = MccAvP "];
(*Point data: A vs FM Av inverse ci, BLACK *)
ToExpression["p" <> ToString[Evaluate[State]] <> " = p "];
(* Upper pdf distribution gs *)
ToExpression["pd" <> ToString[Evaluate[State]] <> " = pd "];
(* Lower pdf distribution gs *)
ToExpression["pu" <> ToString[Evaluate[State]] <> " = pu "];
(* Upper areole distribution gs *)
ToExpression["pl" <> ToString[Evaluate[State]] <> " = pl "];
(* Lower areole distribution gs *)
ToExpression["pT" <> ToString[Evaluate[State]] <> " = pT "];
(* Total areole distribution added in parallel gs
 for water loss CO2 gain  and not for inert gas transit *)
```

#### Accumulate Data

```
In[•]:= ToExpression["gmd" <> ToString[Evaluate[State]] <> " = gmd "];
        ToExpression["γtd" <> ToString[Evaluate[State]] <> " = γtd "];
        ToExpression["Ogias" <> ToString[Evaluate[State]] <> " = Ogias "];
        ToExpression["Ogiasc" <> ToString[Evaluate[State]] <> " = Ogiasc "];
        ToExpression["OgiascErr" <> ToString[Evaluate[State]] <> " = OgiascErr "];
        ToExpression["Odci" <> ToString[Evaluate[State]] <> " = Odci "];
        ToExpression["gst" <> ToString[Evaluate[State]] <> " = gst "];
        ToExpression["AkGT" <> ToString[Evaluate[State]] <> " = AkGT "];
        ToExpression["Egs" <> ToString[Evaluate[State]] <> " = Egs "];
        ToExpression["LFA" <> ToString[Evaluate[State]] <> " = LFA "];
        ToExpression["LFAErr" <> ToString[Evaluate[State]] <> " = LFAErr "];
        ToExpression["ciAvgRefErr" <> ToString[Evaluate[State]] <> " = ciAvgRefErr "];
        ToExpression["ciAvgCorErr" <> ToString[Evaluate[State]] <> " = ciAvgCorErr "];
        ToExpression["ciUErr" <> ToString[Evaluate[State]] <> " = ciUErr "];
        ToExpression["ciLErr" <> ToString[Evaluate[State]] <> " = ciLErr "];
        ToExpression["ciUCorErr" <> ToString[Evaluate[State]] <> " = ciUCorErr "];
        ToExpression["gsuErr" <> ToString[Evaluate[State]] <> " = gsuErr "];
        ToExpression["gsuCorErr" <> ToString[Evaluate[State]] <> " = gsuCorErr "];
        ToExpression["NRMSEU" <> ToString[Evaluate[State]] <> " = NRMSEU "];
        ToExpression["NRMSEL" <> ToString[Evaluate[State]] <> " = NRMSEL "];
        ToExpression["RMSEU" <> ToString[Evaluate[State]] <> " = RMSEU "];
        ToExpression["RMSEL" <> ToString[Evaluate[State]] <> " = RMSEL "];
        ToExpression["NOdci" <> ToString[Evaluate[State]] <> " = NOdci "];
        ToExpression["OgmErr" <> ToString[Evaluate[State]] <> " = OgmErr "];
        ToExpression["OgmRefErr" <> ToString[Evaluate[State]] <> " = OgmRefErr "];
        ToExpression["OgmCorErr" <> ToString[Evaluate[State]] <> " = OgmCorErr"];
        ToExpression["MgmkErr" <> ToString[Evaluate[State]] <> " = MgmkErr "];
        ToExpression["MgiasckErr" <> ToString[Evaluate[State]] <> " = MgiasckErr"];
```

### 3. Create bimodal distribution of stomatal conductances as function of instances on y axis

#### Specify upper and lower gs distributions (normalized to leaf area), alignment (1,0), and # of areoles for discretization (Anum)

*In[•]:=*

```
State = 3;
align = alignlist〚State〛;
(* set alighment to 1 for upper low matched to lower low gs,
or 0 for upper low matched to lower high gs *)
(* number of areoles *)
```

*In[•]:=*

```
ToExpression["γu=" <> "Dsu" <> ToString[Evaluate[State]]]
```

*Out[•]=*

$$1.32981\, e^{-22.2222\,(-0.7+x)^2} + 1.32981\, e^{-22.2222\,(-0.4+x)^2}$$

*In[•]:=*

```
ToExpression["γl=" <> "Dsl" <> ToString[Evaluate[State]]]
```

*Out[•]=*

$$1.32981\, e^{-22.2222\,(-0.7+x)^2} + 1.32981\, e^{-22.2222\,(-0.4+x)^2}$$

#### Find normalization condition: Laisk eq 4 such that y axis is proportion of all stomata/leaf area characterized by that conductance value given by the x axis

*In[•]:=*

$$\text{norm} = \text{Re}\left[\int_0^\infty \gamma u \, dx\right]$$

*Out[•]=*

0.998084

*In[•]:=*

```
γun = γu / norm
```

*Out[•]=*

$$1.00192 \left(1.32981\, e^{-22.2222\,(-0.7+x)^2} + 1.32981\, e^{-22.2222\,(-0.4+x)^2}\right)$$

*In[•]:=*

$$\text{Re}\left[\int_0^\infty \gamma un \, dx\right]$$

*Out[•]=*

1.

```
In[•]:= p = Plot[γun, {x, 0, xrange}, PlotRange → All, PlotStyle → {clist〚State〛, Thick}]
```

Out[•]=

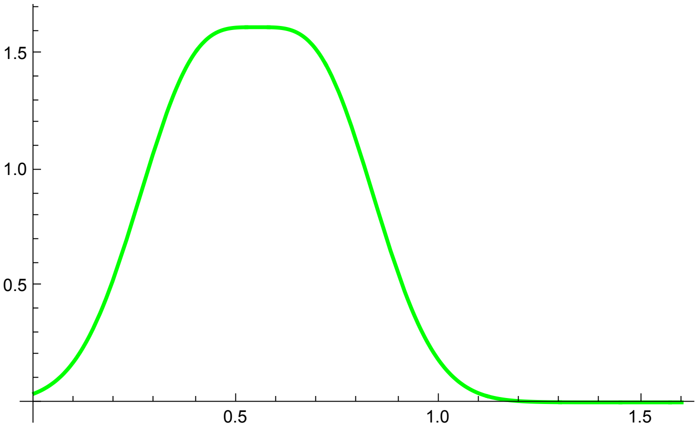


##### What is the mean values of this distribution of conductances?

In[•]:= $\text{gsu} = \text{Re}\left[\int_0^{\infty} \gamma\text{un}\, x\, dx\right]$

Out[•]=

0.551145

#### Total Conductance two sides plus $\gamma$m (inert gas experiment): find apparent gias from inert gas experiment

##### Try to discretize gs; first find the bounding gs values from low to high that describe equal fractions of leaf area

```
In[•]:= Clear[y]

In[•]:= gint = Table[0, Anum];

In[•]:= areole = Table[0, Anum];
```

In[•]:= $\text{Do}\Big[\text{sol} = \text{NSolve}\left[\int_0^{y} \gamma\text{un}\, dx == i / \text{Anum}, y, \text{Reals}\right];$

```
areole〚i〛 = i / Anum - (i - 1) / Anum;
y = y /. sol;
gint〚i〛 = y〚1〛;
Clear[y], {i, 1, Anum - 1}]
```

In[•]:= $\text{SolL} = \text{NSolve}\left[\int_0^{y} \gamma\text{un}\, dx == .99999, y, \text{Reals}\right]$

Out[•]=

{{y → 1.31619}}

*In[•]:=*

```
yL = y /. SolL
```

*Out[•]=*

```
{1.31619}
```

*In[•]:=*

```
gint〚Anum〛 = yL〚1〛
```

*Out[•]=*

```
1.31619
```

##### Find the average value of gs for each of these intervals

*In[•]:=*

```
gdisc = Table[0, Length[gint]];
```

*In[•]:=*

$$\text{gdisc}[\![1]\!] = \text{Re}\left[\int_0^{\text{gint}[\![1]\!]} \gamma\text{un}\, x \, dx\right]$$

*Out[•]=*

```
0.000642919
```

*In[•]:=*

$$\text{Do}\left[\text{gdisc}[\![i]\!] = \text{Re}\left[\int_{\text{gint}[\![i-1]\!]}^{\text{gint}[\![i]\!]} \gamma\text{un}\, x \, dx\right], \{i, 2, \text{Anum}\}\right]$$

##### gdisc are the average conductances for each equal area patch of areole (1/L): sum them up to find the global average (equal weights add to 1)

*In[•]:=*

$$\sum_{i=1}^{\text{Anum}} \text{gdisc}[\![i]\!]$$

*Out[•]=*

```
0.551131
```

---

#### Lower surface

##### Find normalization condition: Laisk eq 4 such that y axis is proportion of all stomata/leaf area characterized by that conductance value given by the x axis

*In[•]:=*

$$\text{norm} = \text{Re}\left[\int_0^{\infty} \gamma\text{l} \, dx\right]$$

*Out[•]=*

```
0.998084
```

*In[•]:=*

```
γln = γl / norm
```

*Out[•]=*

$$1.00192 \left(1.32981\, e^{-22.2222\,(-0.7+x)^2} + 1.32981\, e^{-22.2222\,(-0.4+x)^2}\right)$$

*In[•]:=* $\mathbf{Re}\left[\int_0^{\infty} \gamma \mathrm{ln}\, dx\right]$

*Out[•]=*

1.

*In[•]:=*

```
pd = Plot[-γln, {x, 0, xrange}, PlotStyle → {clist〚State〛, Thick}, PlotRange → All]
```

*Out[•]=*

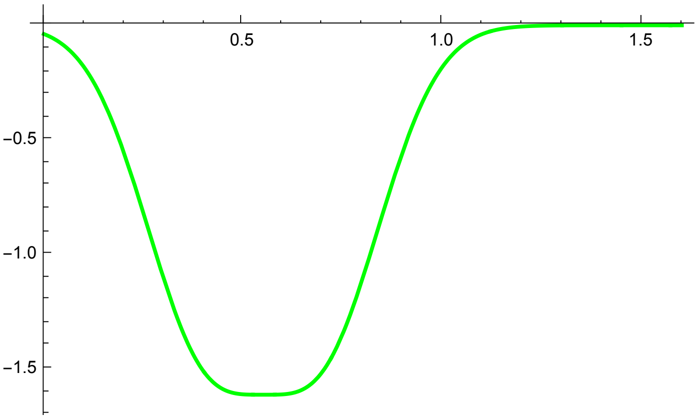


#### What is the mean values of this distribution of conductances?

*In[•]:=* $\mathbf{gsl} = \mathbf{Re}\left[\int_0^{\infty} \gamma \mathrm{ln}\; x\, dx\right]$

*Out[•]=*

0.551145

#### Try to discretize gs; first find the bounding gs values from low to high that describe equal fractions of leaf area

*In[•]:=*

```
Clear[y]
```

*In[•]:=*

```
gintl = Table[0, Anum];
```

*In[•]:=*

```
areole = Table[0, Anum];
```

*In[•]:=* $\mathrm{Do}\Big[\mathrm{sol} = \mathrm{NSolve}\left[\int_0^{y} \gamma \mathrm{ln}\, dx == i / \mathrm{Anum},\ y,\ \mathrm{Reals}\right];$

```
 areole〚i〛 = i / Anum - (i - 1) / Anum;
 y = y /. sol;
 gintl〚i〛 = y〚1〛;
 Clear[y], {i, 1, Anum - 1}]
```

*In[•]:=* $\mathrm{SolL} = \mathrm{NSolve}\left[\int_0^{y} \gamma \mathrm{ln}\, dx == .99999,\ y,\ \mathrm{Reals}\right]$

*Out[•]=*

```
{{y → 1.31619}}
```

*In[•]:=*

```
yL = y /. SolL
```

*Out[•]=*

```
{1.31619}
```

*In[•]:=*

```
gintl〚Anum〛 = yL〚1〛
```

*Out[•]=*

```
1.31619
```

Find the average value of gs for each of these intervals

*In[•]:=*

```
gdiscL = Table[0, Length[gint]];
```

*In[•]:=*

```
gdiscl = Table[0, Length[gint]];
```

*In[•]:=*

$$\text{gdiscL}[\![1]\!] = \text{Re}\left[\int_{0}^{\text{gintl}[\![1]\!]} \gamma\text{ln x} \, dx\right]$$

*Out[•]=*

```
0.000642919
```

*In[•]:=*

$$\text{Do}\left[\text{gdiscL}[\![i]\!] = \text{Re}\left[\int_{\text{gintl}[\![i-1]\!]}^{\text{gintl}[\![i]\!]} \gamma\text{ln x} \, dx\right], \{i, 2, \text{Anum}\}\right]$$

gdisc are the average conductances for each equal area patch of areole (1/L): sum them up to find the global average (equal weights add to 1)

*In[•]:=*

$$\sum_{i=1}^{\text{Anum}} \text{gdiscL}[\![i]\!]$$

*Out[•]=*

```
0.551131
```

Both gdisc gdiscL run low to high: To invert gdiscl for unaligned, or preserve order for aligned

*In[•]:=*

```
If[align ≠ 1, Do[gdiscl〚i + 1〛 = gdiscL〚Anum - i〛, {i, 0, Anum - 1}], gdiscl = gdiscL];
```

Find $\gamma$ta, the total true conductance of each areole as seen by an inert gas transiting across leaf

*In[•]:=*

```
γta = Table[0, Anum];
```

*In[•]:=*

$$\text{Do}\left[\gamma\text{ta}[\![i]\!] = \frac{1}{\frac{1}{\text{gdisc}[\![i]\!]} + \frac{\text{Anum}}{\gamma\text{m}} + \frac{1}{\text{gdiscl}[\![i]\!]}}, \{i, 1, \text{Anum}\}\right]$$

Sum total conductances of each areole in parallel across leaf to find total leaf conductance as for inert gas,
and also sum the stomatal (surface) conductances of each areole for each

##### surface, and then use these to find the conventional Ohmic definition of whole leaf gm [1/gm=1/gt-1/gsu-1/gsl], gmd (as opposed to the true value, γm):

*In[•]:=*
$$\gamma td = \sum_{i=1}^{Anum} \gamma ta[\![i]\!]\,;$$

*In[•]:=*
$$gsu = \sum_{i=1}^{Anum} gdisc[\![i]\!]\,;$$

*In[•]:=*
$$gsl = \sum_{i=1}^{Anum} gdiscl[\![i]\!]\,;$$

```
In[•]:= gst = 1 / (1 / gsu + 1 / gsl);
```

*In[•]:=*
$$gmd = \frac{1}{\frac{1}{\gamma td} - \frac{1}{gsu} - \frac{1}{gsl}}\,;$$

##### Plot areole by areole conductances: upper, lower total (in parallel for CO2 uptake, not inert gas transport)

```
In[•]:= pu = ListPlot[Anum * gdisc, PlotStyle → clist〚State〛];

In[•]:= pl = ListPlot[Anum * gdiscl, PlotStyle → clist〚State〛];

In[•]:= gdiscT = Table[0, Anum];

In[•]:= Do[gdiscT〚i〛 = Anum (gdisc〚i〛 + gdiscl〚i〛), {i, 1, Anum}]

In[•]:= pT = ListPlot[gdiscT, PlotStyle → clist〚State〛];
```

##### Describe normalized dispersion of areole conductances around mean for each surface

```
In[•]:= sqergsu = Table[0, Anum];
        sqergsl = Table[0, Anum];

In[•]:= Do[sqergsu〚i〛 = (Anum gdisc〚i〛 - gsu)^2, {i, 1, Anum}]

In[•]:= Do[sqergsl〚i〛 = (Anum gdiscl〚i〛 - gsl)^2, {i, 1, Anum}]

In[•]:= RMSEU = Sqrt[Total[sqergsu] / Anum];

In[•]:= RMSEL = Sqrt[Total[sqergsl] / Anum];

In[•]:= NRMSEU = RMSEU / gsu;
        NRMSEL = RMSEL / gsl;
```

#### Calculations of areole by areole A for Wong exp with net A

### from lower cuvette zero

As vcmax is scaled to whole leaf, need to solve each areole as if it were a whole leaf: gs is re-normalized to whole leaf by Anum, and when totaling Ak to find gas exchange observed value (whole leaf) divide total by Anum.
Two ways to solve:
1. For Wong exp, simultaneously fit co2 in lower cuvette ‘cl’ and all Ak subject to constraint that sum of all lower co2 fluxes “Alow’ is zero. Ak is areole assimilation, Alow and Ahigh are the co2 fluxes across lower and upper areole surfaces.
2. For cuvette with lower cl known.

Declare variables

```
In[•]:= Ak = Table[Symbol["A" <> ToString[i]], {i, Anum}];

In[•]:= Avk = Table[0, Length[Anum]];

In[•]:= solk = Table[0, Anum];
        ciUk = Table[0, Anum];
        ciLk = Table[0, Anum];
        AUk = Table[0, Anum];
        ALk = Table[0, Anum];
        At = Table[Atot, Length[Ak]];
        Aktot = Table[0, Anum];
        lowA = Table[0, Anum];
        highA = Table[0, Anum];
        avgc = Table[0, Anum];
        cck = Table[0, Anum];
        fc = Table[0, Anum];
        sol = Table[0, Length[calist]]

Out[•]=
        {0, 0, 0, 0, 0, 0, 0, 0, 0}
```

Create a table of areole solutions to be solved for individual Aks and cl given stomatal distributions and cu.

```
In[•]:= Do[fc〚i〛 = c[Anum gdisc〚i〛, Anum gdiscl〚i〛, Ak〚i〛], {i, 1, Anum}]
        (* At this point Ak is a list of variables A1,A2...A100 *)

In[•]:= fc;
```

#### Find expressions from avg ci for cc,k to feed into Farquhar model to find areole specific A (Ak)

*In[•]:=* $\text{avgc} = \frac{1}{L} \int_0^L \text{fc} \, dz;$

```
In[•]:= cck = avgc - Ak / gm;
```

#### Find expressions for fluxes of CO2 from each areole as functions of Ak and cl

*In[•]:=* $\text{lowA} = -\frac{\phi \, \text{cD}}{1.6 \, \tau} \partial_z \, \text{fc} \; /. \; z \to L;$

*In[•]:=* $\text{highA} = -\frac{\phi \, \text{cD}}{1.6 \, \tau} \partial_z \, \text{fc} \; /. \; z \to 0;$

#### Find expressions for Farquhar model A for each areole Avk from avg ci expressions as functions of Ak and cl and start equation list with constraint all lower fluxes sum to zero

```
In[•]:= Avk = Av /. cc → cck;

In[•]:= EQlist = Table[0, Anum + 1];

In[•]:= EQlist〚1〛 = Total[lowA] == 0;

In[•]:= EQlist;
```

#### Add equalities between Farquhar model total assimilation per areole ‘Avk’ and total flux across upper and lower surfaces ‘highA-lowA’ (note sign convention: lower out is positive)

```
In[•]:= Do[ EQlist〚i + 1〛 = Avk〚i〛 == highA〚i〛 - lowA〚i〛, {i, 1, Anum}]
        seeds = Table[0, Anum + 1];

In[•]:= seeds〚1〛 = Transpose[{cl, cu}];

In[•]:= Aseed = Transpose[{Ak, At}];

In[•]:= Do[seeds〚i + 1〛 = Aseed〚i〛, {i, 1, Anum}];
```

#### Find solution to system for areole specific Ak and cl by equating all lower fluxes to zero<br>Loop through all ca values for A/ci curve, setting cu to ca and then solving system and building table of solutions for each ca.

```
In[•]:= seeds;
```

```
In[•]:= Do[ca = calist〚j〛;
  EQlistcu = EQlist /. cu → calist〚j〛;
  seedscu = seeds /. cu → calist〚j〛;
  sol〚j〛 = FindRoot[EQlistcu, seedscu, MaxIterations → 200], {j, 1, Length[calist]}]
```

##### Pull out particular solutions at ca=400 ‘calist[[8]]’ for all areole assimilation rates ‘Ak’ and and all areole ci gradients ‘fc.’

```
In[•]:= Aksol = Ak /. sol〚8〛 /. cu → calist〚8〛;

In[•]:= fcsol = fc /. sol〚8〛 /. cu → calist〚8〛;
```

##### Find upper and lower ci cl

```
In[•]:= ciUk = fcsol /. z → 0 /. cu → calist〚8〛;

In[•]:= ciLk = fcsol /. z → L /. cu → calist〚8〛;

In[•]:= clow = cl /. sol〚8〛 /. cu → calist〚8〛;

In[•]:= dcik = (ciUk - ciLk); (* dci for each areole *)
```

##### Find areole scale fluxes (pos is inward: sum for each leaf surface and add for total A) from cu=400 sol

```
In[•]:= Do[AUk〚i〛 = gdisc〚i〛/1.6 (cu - ciUk〚i〛), {i, 1, Anum}]

In[•]:= Do[ALk〚i〛 = gdiscl〚i〛/1.6 (clow - ciLk〚i〛), {i, 1, Anum}]

In[•]:= Do[Aktot〚i〛 = AUk〚i〛 + ALk〚i〛 /. cu → calist〚8〛, {i, 1, Anum}]
```

#### Check solution conserves CO2

##### Find average ci and cc in each individual areole

```
In[•]:= cikM = avgc /. sol〚8〛 /. cu → calist〚8〛;
cckM = cikM - Aksol / gm;
```

##### Find A for each areole based on avg cc and Av Farquhar model (should match Ak as used avg cc to drive areole model)

```
In[•]:= AvkMcc = 10^6 Av /. cc → cckM /. cu → calist〚8〛; (* areole scale Farquhar model *)
```

##### Find totals at leaf level for different representations of total A

*In[•]:=*

```
10^6 Total[Aksol] / Anum (* Areole  solutions for Ak *)
```

*Out[•]=*

```
23.9771
```

*In[•]:=*

```
10^6 Total[Aktot] (* Sum upper and lower CO2 fluxes for each areole *)
```

*Out[•]=*

```
23.9771
```

*In[•]:=*

```
Total[AvkMcc] / Anum
 (* Areole scale Farquahr model mean, should be exactly Aktot *)
```

*Out[•]=*

```
23.9771
```

*In[•]:=*

```
10^6 Av /. cc → Total[cckM] / Anum
   (* Farquhar model inverted at leaf scale based on average areole mean ci *)
```

*Out[•]=*

```
24.011
```

##### Check upper and lower individual areole fluxes of CO2: ‘LFA’ is total absolute fluxes from lower surface as index of how out of EQ ind areoles are.

*In[•]:=*

```
AUksol = Table[0, Anum];
ALksol = Table[0, Anum];
Do[AUksol〚i〛 = gdisc〚i〛/1.6 (cu - ciUk〚i〛) /. cu → calist〚8〛, {i, 1, Anum}];
Do[ALksol〚i〛 = gdiscl〚i〛/1.6 (clow - ciLk〚i〛), {i, 1, Anum}];
AUksol 10^6 Anum;
ALksol 10^6 Anum;
(AUksol + ALksol) 10^6 Anum;
Total[ALksol] (* Expected value zero *)
LFA = Total[Abs[ALksol]] 10^6
```

*Out[•]=*

$1.07997 \times 10^{-20}$

*Out[•]=*

```
2.96637
```

*In[•]:=*

```
LFAErr = 100 LFA / (Total[(AUksol + ALksol)] 10^6 )
```

*Out[•]=*

```
12.3717
```

#### Find Ohmic Equivalent terms as observed by gas

exchange, or as corrected by giascref from prior experiment (O_Ref) or giascRef and walked up from CiL==CL (O_Cor).

Note that nice to show that 1D average Ohmic framework holds for calculations that involve avg c co2 concentrations, homogenous conductances (giasc, gm) even if A non-homogenous?

That is, if ciu=cu-A/gsu is broken and ciu not equal to mean areole ciu Mciuk, does Mciavg=Mciuk-AkGT/3 giasc?
Or, does InvFM(MAk)=Mcck=Mciuk-MAk(1/(3 giasc)+1/gm)?
In Words: Does inverse model of mean A give a cc equal to the mean cc across all areoles, and is this equal to the mean ciu across all areoles expected from the drop in Co2 from mean A and true gias,c and gm?

```
In[•]:= AkGT = Total[Aktot];
        (* Gas ex measures total CO2 flux into leaf: for some experiments lower
           is net zero aso thia represents total CO2 into upper surface *)
```

Ohmic model ci,u based on observed upper surface gx (AkGT, gsu)

```
In[•]:= Ocui = cu - 1.6 AkGT / gsu /. cu → calist〚8〛
Out[•]=
        0.000330391
```

Ohmic ci,l based on zero lower net flux

```
In[•]:= Ocli = clow ;(* Ohmic lower ci*)
```

#### Delta ci from Ohmic models

```
In[•]:= Odci = Ocui - Ocli; (*Ohmic delta ci through leaf*)
```

#### Find Ohmic gias in water units from Parkhurst model of ci with uptake from one surface

```
In[•]:= ORiasc = 2 Odci / AkGT (* Ohmic IAS Res to co2 based on Parkhurst idea that for
            homogeneous uptake through thickness avg co2 mol travels half distance *)
Out[•]=
        0.721916

In[•]:= Ogiasc = 1 / ORiasc (* compare to giasc *)
Out[•]=
        1.3852

In[•]:= ORias = ORiasc / 1.6 (* Ohmic IAS Res to H2O*)
Out[•]=
        0.451197

In[•]:= Ogias = 1 / ORias (* Ohmic gias for water, compare to gias *)
Out[•]=
        2.21633

In[•]:= Oavgci = Ocui - AkGT / (3 Ogiasc)
Out[•]=
        0.000324622
```

#### Ohmic average ci and cui computed using ‘true’ reference giasc

#### State 1 only: Set giascref value to current giasc

```
In[•]:= OgiascRef = If[State == 1, Ogiasc, OgiascRef] (* Set ref value for remaining sims *)
Out[•]=
        1.48689

In[•]:= OcuiCor = clow + AkGT / (2 OgiascRef)
           (* Ohmic upper ci 'corrected' for unsat with reference state Ogiasc *)
Out[•]=
        0.0003298

In[•]:= OavgciRef = Ocui - AkGT / (3 OgiascRef) (* Ohmic avg ci
            using a giascref measured in first state and assumed constant *)
Out[•]=
        0.000325016
```

```
In[•]:= OavgciCor = OcuiCor - AkGT / (3 OgiascRef)
            (* Ohmic avg ci 'corrected' for unsat with reference state giasc *)
Out[•]=
        0.000324424
```

#### Areole (true) ci measures and aggregates (mean across areoles ))

```
In[•]:= ciukM = Total[ciUk] / Anum;

In[•]:= cilkM = Total[ciLk] / Anum;

In[•]:= McckM = Total[cckM] / Anum ; (* mean of cc's across areoles *)

In[•]:= McikM = Total[cikM] / Anum; (* mean of average ci's across areoles *)

In[•]:= dcikM = Total[dcik] / Anum; (* average dci across all areoles *)

In[•]:= Mgmk = AkGT / (McikM - McckM)
Out[•]=
        0.2

In[•]:= Mgiasck = AkGT / (3 (ciukM - McikM))
Out[•]=
        1.57031

In[•]:= MgmkErr = (gm - Mgmk) / gm;
        MgiasckErr = (giasc - Mgiasck) / giasc;
```

##### Inverse modeling of Ohmic avg ci, ciu, cc from true FM fed A averaged across leaf surface and true gm, giasc compared to areole mean quantities:<br>Expected to hold for all sims (Check) as products of areole specific properties with constants (gm, giasc) should be well-behaved.

```
In[•]:= MccAv = cc /. FindRoot[AkGT == Av, {cc, McckM}]
Out[•]=
        0.000197629

In[•]:= MciAv = MccAv + AkGT / gm
Out[•]=
        0.000317514

In[•]:= MciAVErr = 100 (McikM - MciAv) / McikM
Out[•]=
        0.0920639

In[•]:= MciuAv = MciAv + AkGT / (3 giasc)
Out[•]=
        0.000322604
```

```
In[•]:= MciuAvErr = 100 (ciukM - MciuAv) / ciukM
Out[•]=
        0.0906127
```

#### Ohmic gm inference based on current observed gias,c AkGT and inverted FM to get Ohmic cc (MccAv)

```
In[•]:= Ogm = AkGT / (Oavgci - MccAv) (* Allows giasc to change in reponse to info about
          dci from zero net lower flux and so absorb error: expect compensates *)
Out[•]=
        0.188807
```

#### Ohmic gm from Ocui and gias,c corrected back to ref state

```
In[•]:= OgmRef = AkGT / (OavgciRef - MccAv) (* using ref state from
          first run should lead to large errors as distribution changes *)
Out[•]=
        0.188222
```

#### Ohmic gm from cui walked up from cL and gias,c corrected back to ref state

```
In[•]:= OgmCor = AkGT / (OavgciCor - MccAv)
Out[•]=
        0.189101
```

#### Ohmic errors relative to true areole means: This comparison is valid if areole means behave well above

```
In[•]:= ciAvgRefErr = 100 (MciAv - OavgciRef) / MciAv
          (* Percent error of average ci walked down from Ociu and ref giasc *)
Out[•]=
        -2.36268

In[•]:= ciAvgCorErr = 100 (MciAv - OavgciCor) / MciAv
          (* Percent error of average ci walked down from OciuCor and ref giasc *)
Out[•]=
        -2.17626

In[•]:= ciUErr =  100 (ciukM - Ocui) / ciukM
          (* Percent error of upper ci calculated gas ex vs true areole mean value *)
Out[•]=
        -2.32112

In[•]:= ciLErr = 100 (cilkM - Ocli) / cilkM
Out[•]=
        -2.05372
```

```
In[•]:= ciUCorErr =
         100 (ciukM - OcuiCor) / ciukM (* Error in ciu walked up from clow with giascref *)
Out[•]=
        -2.13781

In[•]:= gsuErr = 100 (gsu - (1.6 AkGT / (cu - MciuAv))) / gsu /.
          cu → calist〚8〛 (* Percent error in gsu relative to value that gives correct
            Fm expected value in OHmic calculation: gsu is true average for surface,
           but as it is variable at areole level and A is too so the ratio of the
            averages misbehaves. Suppressing as not sure makes sense to show? *)
Out[•]=
        10.0618

In[•]:= gsuCorErr =
         100 (gsu - (1.6 AkGT / (cu - OcuiCor))) / gsu /. cu → calist〚8〛 (*error in inferenece
            of gsu based on correcting from lower surface with ref giasc *)
Out[•]=
        0.843162

In[•]:= NOdci = Odci / dcikM (* cui-clow relative to true mean areole dci *)
Out[•]=
        1.13363

In[•]:= OgmErr = 100 (gm - Ogm) / gm
Out[•]=
        5.59657

In[•]:= OgmRefErr = 100 (gm - OgmRef) / gm
Out[•]=
        5.889

In[•]:= OgmCorErr = 100 (gm - OgmCor) / gm
Out[•]=
        5.44968

In[•]:= OgiascErr = 100 (giasc - Ogiasc) / giasc;
```

#### Plot A/ci results

```
In[•]:= fmcc = 10^-6 Table[10 i, {i, 1, 40}];

In[•]:= fmA = Av /. cc → fmcc;

In[•]:= fmAcc = Transpose[{fmcc, fmA}];
        fmAccP = ListPlot[fmAcc, PlotStyle → Black, Joined → True];
        (* True Farquhar model A/ci relation at areole scale *)

In[•]:= OciavgP = ListPlot[{{Oavgci, AkGT}}, PlotStyle → Purple]; (* find avg ci
         from PM and walking down from ciu using giasc from current state *)
```

```
In[•]:= OciavgPref = ListPlot[{{OavgciRef, AkGT}}, PlotStyle → Red];
        (* find avg ci from PM and walking down from ciu using
         a giascref from ref state and assuming does not change. *)

In[•]:= OavgciPCor = ListPlot[{{OavgciCor, AkGT}}, PlotStyle → Magenta];

In[•]:= OcuiCorP = ListPlot[{{OcuiCor, AkGT}}, PlotStyle → Orange];
        (* find ciu  walking up from cil using giasc,ref from ref state. *)

In[•]:= OcuiP = ListPlot[{{Ocui, AkGT}}, PlotStyle → Blue]; (* gas x cui *)

In[•]:= McckMP = ListPlot[{{McckM, AkGT}}, PlotStyle → Green];
        (* Measured A vs actual mean areole average ci*)

In[•]:= MccAvP = ListPlot[{{MccAv, AkGT}}, PlotStyle → Black];
        (* Measured A vs FM Av inverse ci*)

In[•]:= Show[MccAvP, McckMP]
```

Out[•]=

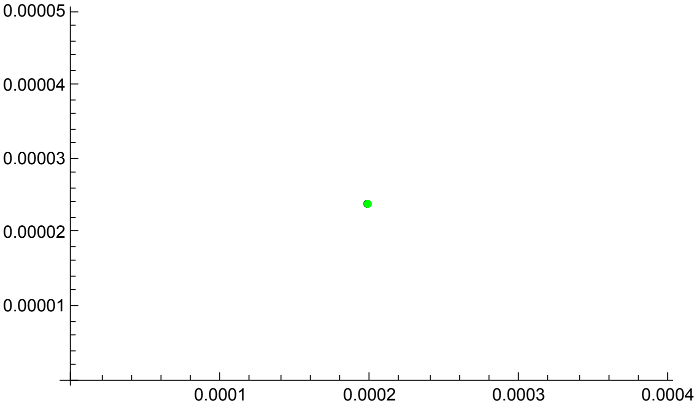


```
In[•]:= Show[fmAccP, OciavgP, OciavgPref, OcuiCorP, OcuiP, OavgciPCor, MccAvP]
```

Out[•]=

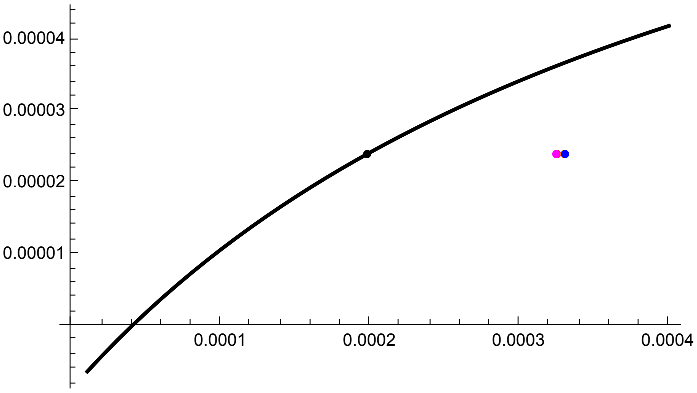

#### Scaled A/ci curves at areole scale: ‘acik’ is areole avg ci and A from solution so should follow FM; aciUk is ciU vs sum of upper and lower fluxes (should be equal to Aksol) but will show deviation from FM to extent lower fluxes non-zero.

```
In[•]:= Acik = Transpose[{10^6 cikM, 10^6 Aksol}];
        AciUk = Transpose[{10^6 ciUk, 10^6 Anum Aktot}];
        AUciUk = Transpose[{10^6 ciUk, 10^6 Anum AUksol}];

In[•]:= AcikP = ListPlot[Acik, PlotStyle → {Red, Thick}];

In[•]:= AciUkP = ListPlot[AciUk, PlotStyle → {Blue, Thick}];

In[•]:= AUciUkP = ListPlot[AUciUk, PlotStyle → {Magenta, Thick}];

In[•]:= scfmAci = Transpose[{10^6 fmcc, 10^6 fmA}];
        scfmAciP = ListPlot[scfmAci, PlotStyle → {Black, Thick}, Joined → True];
        (* True Farquhar model A/ci relation at areole scale *)

In[•]:= scOciavgPref = ListPlot[{{10^6 OavgciRef, 10^6 AkGT}},
           PlotStyle → Red, PlotMarkers → "OpenMarkers"]; (* find avg ci
         from PM and walking down from ciu using a giasc from ref state  *)

In[•]:= scOcuiP = ListPlot[{{10^6 Ocui, 10^6 AkGT}},
           PlotStyle → Blue, PlotMarkers → "OpenMarkers"]; (* gas x cui *)
```

*In[•]:=*

```
Show[scfmAciP, AUciUkP, AciUkP, AcikP, scOcuiP,
 scOciavgPref, PlotRange → All, AxesOrigin → {0, 0},
 AxesStyle → Directive[Black, 28], ImageSize → 600, AspectRatio → 1]
```

*Out[•]=*

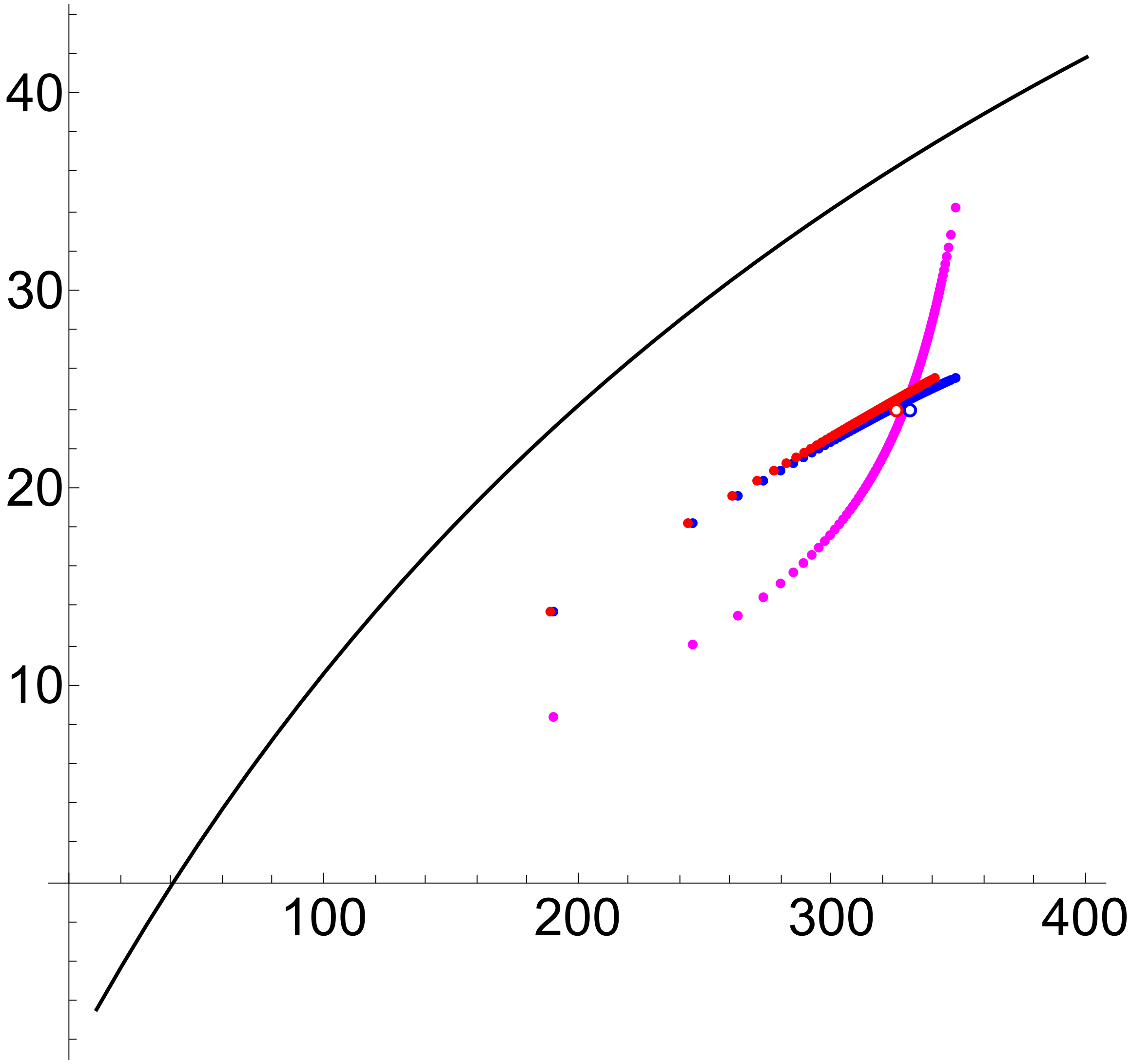


#### Build A Oci_avg curve from all solutions

*In[•]:=*

```
sol〚1〛;
```

*In[•]:=*

```
AllOcui = Table[0, Length[calist]];
AllOavgci = Table[0, Length[calist]];
AllAkGT = Table[0, Length[calist]];
```

*In[•]:=*

```
Do[ca = calist〚j〛;
 Aksol = Ak /. sol〚j〛 /. cu → calist〚j〛;
 fcsol = fc /. sol〚j〛 /. cu → calist〚j〛;
 ciUk = fcsol /. z → 0 /. cu → calist〚j〛;
 ciLk = fcsol /. z → L /. cu → calist〚j〛;
 clow = cl /. sol〚j〛 /. cu → calist〚j〛;
 AkGT = Total[Aksol] / Anum;
 Ocui = cu - 1.6 AkGT / gsu (* Ohmic upper ci*) /. cu → calist〚j〛;
 Oavgci = Ocui - AkGT / (3 Ogiasc);
 AllOcui〚j〛 = Ocui;
 AllOavgci〚j〛 = Oavgci;
 AllAkGT〚j〛 = AkGT;
 OAciu = Transpose[{AllOcui, AllAkGT}];
 OAciavg = Transpose[{AllOavgci, AllAkGT}], {j, 1, Length[calist]}]
```

*In[•]:=*

```
OAciavgP = ListPlot[OAciavg, PlotStyle → Red, Joined → True];
(* State 1 ref curve avg ci PM model and gasx cui *)
OAciuP = ListPlot[OAciu, PlotStyle → Blue, Joined → True];
(* State 1 ref curve gasx cui *)
```

Black line is Farquhar model and areole scale true relation, Red is gas ex A/ci based on Ohmic ci_avg using Ogiasc, Blue is Ohmic A/ciu.

*In[•]:=*

```
Show[OAciuP, fmAccP, OAciavgP, PlotRange → All]
```

*Out[•]=*

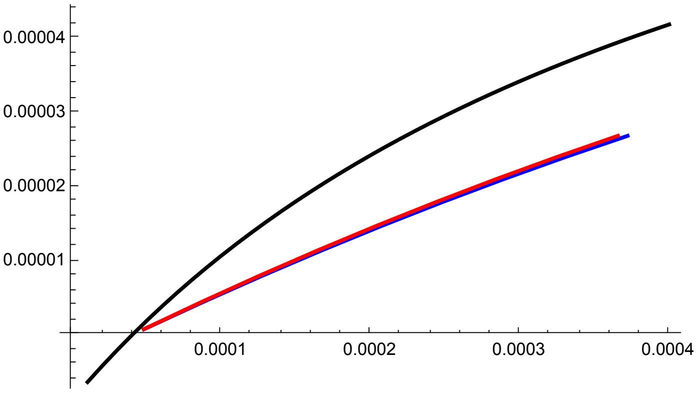


*In[•]:=*

```
Egs = gsu;
```

#### Accumulate Plots: avgciAciP and ciAciP are state 1 ref curves

```
In[•]:= ToExpression["OAciavgP" <> ToString[Evaluate[State]] <> " = OAciavgP "];
(* Aci curve from state of choice RED *)
ToExpression["OAciuP" <> ToString[Evaluate[State]] <> " = OAciuP "];
(* Aciu curve from state of choice BLUE *)
ToExpression["fmAccP" <> ToString[Evaluate[State]] <> " = fmAccP "];
(* Aci curve Farquhar model for kth areole ci, BLACK *)
ToExpression["OciavgPref" <> ToString[Evaluate[State]] <> " = OciavgPref "];
(* Point data: A vs Ohmic(gas ex) avg ci calculated by Parkhurst
   model from Ocui and assuming giascref from state 1, RED *)
ToExpression["OciavgP" <> ToString[Evaluate[State]] <> " = OciavgP "];
(*Point data: A vs  Ohmic (gas ex) avg ci calculated
   by Parkhurst model all current state measurements, PURPLE *)
ToExpression["OavgciPCor" <> ToString[Evaluate[State]] <> " = OavgciPCor "];
(* Point data: A vs Ohmic(gas ex) avg ci calculated by Parkhurst
   model from OcuiCor and  giascref from state 1, MAGENTA *)
ToExpression["OcuiCorP" <> ToString[Evaluate[State]] <> " = OcuiCorP "]; (* Point
 data: A vs Ohmic (gas ex) upper  ci from giasc walking up from clow, Orange *)
ToExpression["OcuiP" <> ToString[Evaluate[State]] <> " = OcuiP "];
(*Point data: A vs  Ohmic (gas ex) upper  ci, BLUE *)
ToExpression["McckMP" <> ToString[Evaluate[State]] <> " = McckMP "];
(*Point data: A vs true mean areole avg ci, GREEN *)
ToExpression["MccAvP" <> ToString[Evaluate[State]] <> " = MccAvP "];
(*Point data: A vs FM Av inverse ci, BLACK *)
ToExpression["p" <> ToString[Evaluate[State]] <> " = p "];
(* Upper pdf distribution gs *)
ToExpression["pd" <> ToString[Evaluate[State]] <> " = pd "];
(* Lower pdf distribution gs *)
ToExpression["pu" <> ToString[Evaluate[State]] <> " = pu "];
(* Upper areole distribution gs *)
ToExpression["pl" <> ToString[Evaluate[State]] <> " = pl "];
(* Lower areole distribution gs *)
ToExpression["pT" <> ToString[Evaluate[State]] <> " = pT "];
(* Total areole distribution added in parallel gs
 for water loss CO2 gain  and not for inert gas transit *)
```

#### Accumulate Data

*In[•]:=*

```
ToExpression["gmd" <> ToString[Evaluate[State]] <> " = gmd "];
ToExpression["γtd" <> ToString[Evaluate[State]] <> " = γtd "];
ToExpression["Ogias" <> ToString[Evaluate[State]] <> " = Ogias "];
ToExpression["Ogiasc" <> ToString[Evaluate[State]] <> " = Ogiasc "];
ToExpression["OgiascErr" <> ToString[Evaluate[State]] <> " = OgiascErr "];
ToExpression["Odci" <> ToString[Evaluate[State]] <> " = Odci "];
ToExpression["gst" <> ToString[Evaluate[State]] <> " = gst "];
ToExpression["AkGT" <> ToString[Evaluate[State]] <> " = AkGT "];
ToExpression["Egs" <> ToString[Evaluate[State]] <> " = Egs "];
ToExpression["LFA" <> ToString[Evaluate[State]] <> " = LFA "];
ToExpression["LFAErr" <> ToString[Evaluate[State]] <> " = LFAErr "];
ToExpression["ciAvgRefErr" <> ToString[Evaluate[State]] <> " = ciAvgRefErr "];
ToExpression["ciAvgCorErr" <> ToString[Evaluate[State]] <> " = ciAvgCorErr "];
ToExpression["ciUErr" <> ToString[Evaluate[State]] <> " = ciUErr "];
ToExpression["ciLErr" <> ToString[Evaluate[State]] <> " = ciLErr "];
ToExpression["ciUCorErr" <> ToString[Evaluate[State]] <> " = ciUCorErr "];
ToExpression["gsuErr" <> ToString[Evaluate[State]] <> " = gsuErr "];
ToExpression["gsuCorErr" <> ToString[Evaluate[State]] <> " = gsuCorErr "];
ToExpression["NRMSEU" <> ToString[Evaluate[State]] <> " = NRMSEU "];
ToExpression["NRMSEL" <> ToString[Evaluate[State]] <> " = NRMSEL "];
ToExpression["RMSEU" <> ToString[Evaluate[State]] <> " = RMSEU "];
ToExpression["RMSEL" <> ToString[Evaluate[State]] <> " = RMSEL "];
ToExpression["NOdci" <> ToString[Evaluate[State]] <> " = NOdci "];
ToExpression["OgmErr" <> ToString[Evaluate[State]] <> " = OgmErr "];
ToExpression["OgmRefErr" <> ToString[Evaluate[State]] <> " = OgmRefErr "];
ToExpression["OgmCorErr" <> ToString[Evaluate[State]] <> " = OgmCorErr"];
ToExpression["MgmkErr" <> ToString[Evaluate[State]] <> " = MgmkErr "];
ToExpression["MgiasckErr" <> ToString[Evaluate[State]] <> " = MgiasckErr"];
```

### 4. Create bimodal distribution of stomatal conductances as function of instances on y axis

#### Specify upper and lower gs distributions (normalized to leaf area), alignment (1,0), and # of areoles for discretization (Anum)

*In[•]:=*

```
State = 4;
align = alignlist〚State〛;
(* set alighment to 1 for upper low matched to lower low gs,
or 0 for upper low matched to lower high gs *)
(* number of areoles *)
```

*In[•]:=*

```
ToExpression["γu=" <> "Dsu" <> ToString[Evaluate[State]]]
```

*Out[•]=*

$$1.32981\, e^{-22.2222\,(-0.75+x)^2} + 1.99471\, e^{-50.\,(-0.3+x)^2}$$

*In[•]:=*

```
ToExpression["γl=" <> "Dsl" <> ToString[Evaluate[State]]]
```

*Out[•]=*

$$1.32981\, e^{-22.2222\,(-0.75+x)^2} + 1.99471\, e^{-50.\,(-0.3+x)^2}$$

#### Find normalization condition: Laisk eq 4 such that y axis is proportion of all stomata/leaf area characterized by that conductance value given by the x axis

*In[•]:=*

$$\text{norm} = \text{Re}\left[\int_0^\infty \gamma u \, dx\right]$$

*Out[•]=*

0.999325

*In[•]:=*

```
γun = γu / norm
```

*Out[•]=*

$$1.00068 \left(1.32981\, e^{-22.2222\,(-0.75+x)^2} + 1.99471\, e^{-50.\,(-0.3+x)^2}\right)$$

*In[•]:=*

$$\text{Re}\left[\int_0^\infty \gamma un \, dx\right]$$

*Out[•]=*

1.

```
In[•]:= p = Plot[γun, {x, 0, xrange}, PlotRange → All, PlotStyle → {clist〚State〛, Thick}]
```

Out[•]=

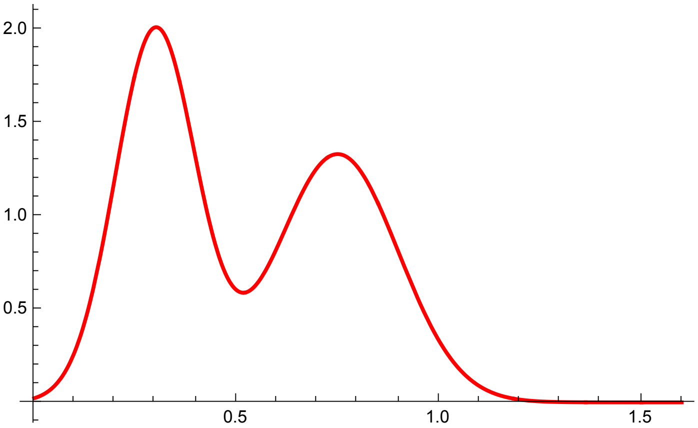


##### What is the mean values of this distribution of conductances?

In[•]:= $\text{gsu} = \text{Re}\left[\int_0^{\infty} \gamma\text{un}\; x \, dx\right]$

Out[•]=

0.525374

#### Total Conductance two sides plus $\gamma$m (inert gas experiment): find apparent gias from inert gas experiment

##### Try to discretize gs; first find the bounding gs values from low to high that describe equal fractions of leaf area

```
In[•]:= Clear[y]
```

```
In[•]:= gint = Table[0, Anum];
```

```
In[•]:= areole = Table[0, Anum];
```

In[•]:= $\text{Do}\Big[\text{sol} = \text{NSolve}\left[\int_0^{y} \gamma\text{un}\, dx == i / \text{Anum}, y, \text{Reals}\right];$

```
areole〚i〛 = i / Anum - (i - 1) / Anum;
y = y /. sol;
gint〚i〛 = y〚1〛;
Clear[y], {i, 1, Anum - 1}]
```

In[•]:= $\text{SolL} = \text{NSolve}\left[\int_0^{y} \gamma\text{un}\, dx == .99999, y, \text{Reals}\right]$

Out[•]=

{{y → 1.36615}}

*In[•]:=*

```
yL = y /. SolL
```

*Out[•]=*

```
{1.36615}
```

*In[•]:=*

```
gint〚Anum〛 = yL〚1〛
```

*Out[•]=*

```
1.36615
```

##### Find the average value of gs for each of these intervals

*In[•]:=*

```
gdisc = Table[0, Length[gint]];
```

*In[•]:=*

$$\text{gdisc}[\![1]\!] = \text{Re}\left[\int_0^{\text{gint}[\![1]\!]} \gamma\text{un}\; x \, dx\right]$$

*Out[•]=*

```
0.000662693
```

*In[•]:=*

$$\text{Do}\left[\text{gdisc}[\![i]\!] = \text{Re}\left[\int_{\text{gint}[\![i-1]\!]}^{\text{gint}[\![i]\!]} \gamma\text{un}\; x \, dx\right], \{i, 2, \text{Anum}\}\right]$$

##### gdisc are the average conductances for each equal area patch of areole (1/L): sum them up to find the global average (equal weights add to 1)

*In[•]:=*

$$\sum_{i=1}^{\text{Anum}} \text{gdisc}[\![i]\!]$$

*Out[•]=*

```
0.52536
```

---

#### Lower surface

##### Find normalization condition: Laisk eq 4 such that y axis is proportion of all stomata/leaf area characterized by that conductance value given by the x axis

*In[•]:=*

$$\text{norm} = \text{Re}\left[\int_0^{\infty} \gamma\text{l} \, dx\right]$$

*Out[•]=*

```
0.999325
```

*In[•]:=*

```
γln = γl / norm
```

*Out[•]=*

$$1.00068 \left(1.32981 \, e^{-22.2222\,(-0.75+x)^2} + 1.99471 \, e^{-50.\,(-0.3+x)^2}\right)$$

*In[•]:=* $\mathbf{Re}\left[\int_0^{\infty} \gamma\mathrm{ln}\, dx\right]$

*Out[•]=*

1.

*In[•]:=*

```
pd = Plot[-γln, {x, 0, xrange}, PlotStyle → {clist〚State〛, Thick}, PlotRange → All]
```

*Out[•]=*

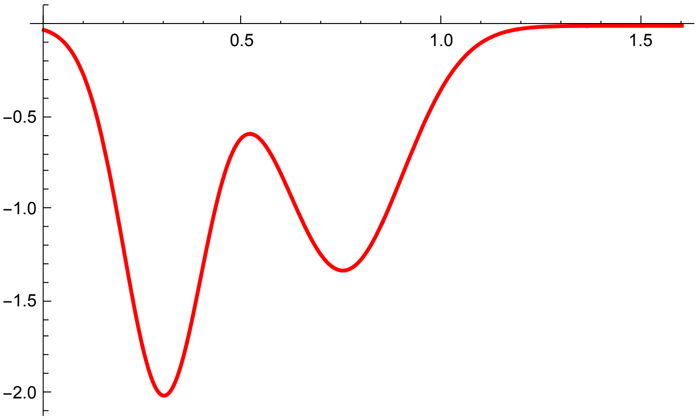


#### What is the mean values of this distribution of conductances?

*In[•]:=* $\mathrm{gsl} = \mathrm{Re}\left[\int_0^{\infty} \gamma\mathrm{ln}\; x\, dx\right]$

*Out[•]=*

0.525374

#### Try to discretize gs; first find the bounding gs values from low to high that describe equal fractions of leaf area

*In[•]:=*

```
Clear[y]
```

*In[•]:=*

```
gintl = Table[0, Anum];
```

*In[•]:=*

```
areole = Table[0, Anum];
```

*In[•]:=* $\mathrm{Do}\Big[\mathrm{sol} = \mathrm{NSolve}\left[\int_0^{y} \gamma\mathrm{ln}\, dx == i / \mathrm{Anum},\ y,\ \mathrm{Reals}\right];$

```
 areole〚i〛 = i / Anum - (i - 1) / Anum;
 y = y /. sol;
 gintl〚i〛 = y〚1〛;
 Clear[y], {i, 1, Anum - 1}]
```

*In[•]:=* $\mathrm{SolL} = \mathrm{NSolve}\left[\int_0^{y} \gamma\mathrm{ln}\, dx == .99999,\ y,\ \mathrm{Reals}\right]$

*Out[•]=*

{{y → 1.36615}}

*In[•]:=*

```
yL = y /. SolL
```

*Out[•]=*

```
{1.36615}
```

*In[•]:=*

```
gintl〚Anum〛 = yL〚1〛
```

*Out[•]=*

```
1.36615
```

##### Find the average value of gs for each of these intervals

*In[•]:=*

```
gdiscL = Table[0, Length[gint]];
```

*In[•]:=*

```
gdiscl = Table[0, Length[gint]];
```

*In[•]:=*

$$\text{gdiscL}[\![1]\!] = \text{Re}\left[\int_{0}^{\text{gintl}[\![1]\!]} \gamma\text{ln x}\, dx\right]$$

*Out[•]=*

```
0.000662693
```

*In[•]:=*

$$\text{Do}\left[\text{gdiscL}[\![i]\!] = \text{Re}\left[\int_{\text{gintl}[\![i-1]\!]}^{\text{gintl}[\![i]\!]} \gamma\text{ln x}\, dx\right], \{i, 2, \text{Anum}\}\right]$$

##### gdisc are the average conductances for each equal area patch of areole (1/L): sum them up to find the global average (equal weights add to 1)

*In[•]:=*

$$\sum_{i=1}^{\text{Anum}} \text{gdiscL}[\![i]\!]$$

*Out[•]=*

```
0.52536
```

##### Both gdisc gdiscL run low to high: To invert gdiscl for unaligned, or preserve order for aligned

*In[•]:=*

```
If[align ≠ 1, Do[gdiscl〚i + 1〛 = gdiscL〚Anum - i〛, {i, 0, Anum - 1}], gdiscl = gdiscL];
```

##### Find $\gamma$ta, the total true conductance of each areole as seen by an inert gas transiting across leaf

*In[•]:=*

```
γta = Table[0, Anum];
```

*In[•]:=*

$$\text{Do}\left[\gamma\text{ta}[\![i]\!] = \frac{1}{\frac{1}{\text{gdisc}[\![i]\!]} + \frac{\text{Anum}}{\gamma\text{m}} + \frac{1}{\text{gdiscl}[\![i]\!]}}, \{i, 1, \text{Anum}\}\right]$$

##### Sum total conductances of each areole in parallel across leaf to find total leaf conductance as for inert gas,<br>and also sum the stomatal (surface) conductances of each areole for each

##### surface, and then use these to find the conventional Ohmic definition of whole leaf gm [1/gm=1/gt-1/gsu-1/gsl], gmd (as opposed to the true value, γm):

*In[•]:=*
$$\gamma td = \sum_{i=1}^{Anum} \gamma ta[\![i]\!]\,;$$

*In[•]:=*
$$gsu = \sum_{i=1}^{Anum} gdisc[\![i]\!]\,;$$

*In[•]:=*
$$gsl = \sum_{i=1}^{Anum} gdiscl[\![i]\!]\,;$$

```
In[•]:= gst = 1 / (1 / gsu + 1 / gsl);
```

*In[•]:=*
$$gmd = \frac{1}{\frac{1}{\gamma td} - \frac{1}{gsu} - \frac{1}{gsl}}\,;$$

##### Plot areole by areole conductances: upper, lower total (in parallel for CO2 uptake, not inert gas transport)

```
In[•]:= pu = ListPlot[Anum * gdisc, PlotStyle → clist〚State〛];

In[•]:= pl = ListPlot[Anum * gdiscl, PlotStyle → clist〚State〛];

In[•]:= gdiscT = Table[0, Anum];

In[•]:= Do[gdiscT〚i〛 = Anum (gdisc〚i〛 + gdiscl〚i〛), {i, 1, Anum}]

In[•]:= pT = ListPlot[gdiscT, PlotStyle → clist〚State〛];
```

##### Describe normalized dispersion of areole conductances around mean for each surface

```
In[•]:= sqergsu = Table[0, Anum];
        sqergsl = Table[0, Anum];

In[•]:= Do[sqergsu〚i〛 = (Anum gdisc〚i〛 - gsu)^2, {i, 1, Anum}]

In[•]:= Do[sqergsl〚i〛 = (Anum gdiscl〚i〛 - gsl)^2, {i, 1, Anum}]

In[•]:= RMSEU = Sqrt[Total[sqergsu] / Anum];

In[•]:= RMSEL = Sqrt[Total[sqergsl] / Anum];

In[•]:= NRMSEU = RMSEU / gsu;
        NRMSEL = RMSEL / gsl;
```

#### Calculations of areole by areole A for Wong exp with net A

### from lower cuvette zero

As vcmax is scaled to whole leaf, need to solve each areole as if it were a whole leaf: gs is re-normalized to whole leaf by Anum, and when totaling Ak to find gas exchange observed value (whole leaf) divide total by Anum.
Two ways to solve:
1. For Wong exp, simultaneously fit co2 in lower cuvette ‘cl’ and all Ak subject to constraint that sum of all lower co2 fluxes “Alow’ is zero. Ak is areole assimilation, Alow and Ahigh are the co2 fluxes across lower and upper areole surfaces.
2. For cuvette with lower cl known.

Declare variables

```
In[•]:= Ak = Table[Symbol["A" <> ToString[i]], {i, Anum}];

In[•]:= Avk = Table[0, Length[Anum]];

In[•]:= solk = Table[0, Anum];
        ciUk = Table[0, Anum];
        ciLk = Table[0, Anum];
        AUk = Table[0, Anum];
        ALk = Table[0, Anum];
        At = Table[Atot, Length[Ak]];
        Aktot = Table[0, Anum];
        lowA = Table[0, Anum];
        highA = Table[0, Anum];
        avgc = Table[0, Anum];
        cck = Table[0, Anum];
        fc = Table[0, Anum];
        sol = Table[0, Length[calist]]

Out[•]=
        {0, 0, 0, 0, 0, 0, 0, 0, 0}
```

Create a table of areole solutions to be solved for individual Aks and cl given stomatal distributions and cu.

```
In[•]:= Do[fc〚i〛 = c[Anum gdisc〚i〛, Anum gdiscl〚i〛, Ak〚i〛], {i, 1, Anum}]
        (* At this point Ak is a list of variables A1,A2...A100 *)

In[•]:= fc;
```

#### Find expressions from avg ci for cc,k to feed into Farquhar model to find areole specific A (Ak)

*In[•]:=* $\text{avgc} = \frac{1}{L} \int_0^L \text{fc} \, dz;$

```
In[•]:= cck = avgc - Ak / gm;
```

#### Find expressions for fluxes of CO2 from each areole as functions of Ak and cl

*In[•]:=* $\text{lowA} = - \frac{\phi \, \text{cD}}{1.6 \, \tau} \, \partial_z \, \text{fc} \; /. \; z \to L;$

*In[•]:=* $\text{highA} = - \frac{\phi \, \text{cD}}{1.6 \, \tau} \, \partial_z \, \text{fc} \; /. \; z \to 0;$

#### Find expressions for Farquhar model A for each areole Avk from avg ci expressions as functions of Ak and cl and start equation list with constraint all lower fluxes sum to zero

```
In[•]:= Avk = Av /. cc → cck;

In[•]:= EQlist = Table[0, Anum + 1];

In[•]:= EQlist〚1〛 = Total[lowA] == 0;

In[•]:= EQlist;
```

#### Add equalities between Farquhar model total assimilation per areole ‘Avk’ and total flux across upper and lower surfaces ‘highA-lowA’ (note sign convention: lower out is positive)

```
In[•]:= Do[ EQlist〚i + 1〛 = Avk〚i〛 == highA〚i〛 - lowA〚i〛, {i, 1, Anum}]
        seeds = Table[0, Anum + 1];

In[•]:= seeds〚1〛 = Transpose[{cl, cu}];

In[•]:= Aseed = Transpose[{Ak, At}];

In[•]:= Do[seeds〚i + 1〛 = Aseed〚i〛, {i, 1, Anum}];
```

#### Find solution to system for areole specific Ak and cl by equating all lower fluxes to zero<br>Loop through all ca values for A/ci curve, setting cu to ca and then solving system and building table of solutions for each ca.

```
In[•]:= seeds;
```

```
In[•]:= Do[ca = calist〚j〛;
         EQlistcu = EQlist /. cu → calist〚j〛;
         seedscu = seeds /. cu → calist〚j〛;
         sol〚j〛 = FindRoot[EQlistcu, seedscu, MaxIterations → 200], {j, 1, Length[calist]}]
```

##### Pull out particular solutions at ca=400 ‘calist[[8]]’ for all areole assimilation rates ‘Ak’ and and all areole ci gradients ‘fc.’

```
In[•]:= Aksol = Ak /. sol〚8〛 /. cu → calist〚8〛;

In[•]:= fcsol = fc /. sol〚8〛 /. cu → calist〚8〛;
```

##### Find upper and lower ci cl

```
In[•]:= ciUk = fcsol /. z → 0 /. cu → calist〚8〛;

In[•]:= ciLk = fcsol /. z → L /. cu → calist〚8〛;

In[•]:= clow = cl /. sol〚8〛 /. cu → calist〚8〛;

In[•]:= dcik = (ciUk - ciLk); (* dci for each areole *)
```

##### Find areole scale fluxes (pos is inward: sum for each leaf surface and add for total A) from cu=400 sol

```
In[•]:= Do[AUk〚i〛 = gdisc〚i〛/1.6 (cu - ciUk〚i〛), {i, 1, Anum}]

In[•]:= Do[ALk〚i〛 = gdiscl〚i〛/1.6 (clow - ciLk〚i〛), {i, 1, Anum}]

In[•]:= Do[Aktot〚i〛 = AUk〚i〛 + ALk〚i〛 /. cu → calist〚8〛, {i, 1, Anum}]
```

#### Check solution conserves CO2

##### Find average ci and cc in each individual areole

```
In[•]:= cikM = avgc /. sol〚8〛 /. cu → calist〚8〛;
        cckM = cikM - Aksol / gm;
```

##### Find A for each areole based on avg cc and Av Farquhar model (should match Ak as used avg cc to drive areole model)

```
In[•]:= AvkMcc = 10^6 Av /. cc → cckM /. cu → calist〚8〛; (* areole scale Farquhar model *)
```

##### Find totals at leaf level for different representations of total A

*In[●]:=*

```
10^6 Total[Aksol] / Anum (* Areole  solutions for Ak *)
```

*Out[●]=*

```
23.5136
```

*In[●]:=*

```
10^6 Total[Aktot] (* Sum upper and lower CO2 fluxes for each areole *)
```

*Out[●]=*

```
23.5136
```

*In[●]:=*

```
Total[AvkMcc] / Anum
 (* Areole scale Farquahr model mean, should be exactly Aktot *)
```

*Out[●]=*

```
23.5136
```

*In[●]:=*

```
10^6 Av /. cc → Total[cckM] / Anum
   (* Farquhar model inverted at leaf scale based on average areole mean ci *)
```

*Out[●]=*

```
23.5604
```

##### Check upper and lower individual areole fluxes of CO2: ‘LFA’ is total absolute fluxes from lower surface as index of how out of EQ ind areoles are.

*In[●]:=*

```
AUksol = Table[0, Anum];
ALksol = Table[0, Anum];
Do[AUksol〚i〛 = gdisc〚i〛/1.6 (cu - ciUk〚i〛) /. cu → calist〚8〛, {i, 1, Anum}];
Do[ALksol〚i〛 = gdiscl〚i〛/1.6 (clow - ciLk〚i〛), {i, 1, Anum}];
AUksol 10^6 Anum;
ALksol 10^6 Anum;
(AUksol + ALksol) 10^6 Anum;
Total[ALksol] (* Expected value zero *)
LFA = Total[Abs[ALksol]] 10^6
```

*Out[●]=*

$8.89385 \times 10^{-21}$

*Out[●]=*

```
4.02938
```

*In[●]:=*

```
LFAErr = 100 LFA / (Total[(AUksol + ALksol)] 10^6 )
```

*Out[●]=*

```
17.1364
```

---

#### Find Ohmic Equivalent terms as observed by gas

exchange, or as corrected by giascref from prior experiment (O_Ref) or giascRef and walked up from CiL==CL (O_Cor).

Note that nice to show that 1D average Ohmic framework holds for calculations that involve avg c co2 concentrations, homogenous conductances (giasc, gm) even if A non-homogenous?

That is, if ciu=cu-A/gsu is broken and ciu not equal to mean areole ciu Mciuk, does Mciavg=Mciuk-AkGT/3 giasc? Or, does InvFM(MAk)=Mcck=Mciuk-MAk(1/(3 giasc)+1/gm)? In Words: Does inverse model of mean A give a cc equal to the mean cc across all areoles, and is this equal to the mean ciu across all areoles expected from the drop in Co2 from mean A and true gias,c and gm?

```
In[•]:= AkGT = Total[Aktot];
        (* Gas ex measures total CO2 flux into leaf: for some experiments lower
           is net zero aso thia represents total CO2 into upper surface *)
```

Ohmic model ci,u based on observed upper surface gx (AkGT, gsu)

```
In[•]:= Ocui = cu - 1.6 AkGT / gsu /. cu → calist〚8〛
Out[•]=
        0.000328389
```

Ohmic ci,l based on zero lower net flux

```
In[•]:= Ocli = clow ;(* Ohmic lower ci*)
```

#### Delta ci from Ohmic models

```
In[•]:= Odci = Ocui - Ocli; (*Ohmic delta ci through leaf*)
```

#### Find Ohmic gias in water units from Parkhurst model of ci with uptake from one surface

```
In[•]:= ORiasc = 2 Odci / AkGT (* Ohmic IAS Res to co2 based on Parkhurst idea that for
            homogeneous uptake through thickness avg co2 mol travels half distance *)
Out[•]=
        0.777911

In[•]:= Ogiasc = 1 / ORiasc (* compare to giasc *)
Out[•]=
        1.28549

In[•]:= ORias = ORiasc / 1.6 (* Ohmic IAS Res to H2O*)
Out[•]=
        0.486195

In[•]:= Ogias = 1 / ORias (* Ohmic gias for water, compare to gias *)
Out[•]=
        2.05679

In[•]:= Oavgci = Ocui - AkGT / (3 Ogiasc)
Out[•]=
        0.000322291
```

#### Ohmic average ci and cui computed using ‘true’ reference giasc

#### State 1 only: Set giascref value to current giasc

```
In[•]:= OgiascRef = If[State == 1, Ogiasc, OgiascRef] (* Set ref value for remaining sims *)
Out[•]=
        1.48689

In[•]:= OcuiCor = clow + AkGT / (2 OgiascRef)
           (* Ohmic upper ci 'corrected' for unsat with reference state Ogiasc *)
Out[•]=
        0.00032715

In[•]:= OavgciRef = Ocui - AkGT / (3 OgiascRef) (* Ohmic avg ci
            using a giascref measured in first state and assumed constant *)
Out[•]=
        0.000323117
```

```
In[•]:= OavgciCor = OcuiCor - AkGT / (3 OgiascRef)
            (* Ohmic avg ci 'corrected' for unsat with reference state giasc *)
Out[•]=
        0.000321878
```

#### Areole (true) ci measures and aggregates (mean across areoles ))

```
In[•]:= ciukM = Total[ciUk] / Anum;

In[•]:= cilkM = Total[ciLk] / Anum;

In[•]:= McckM = Total[cckM] / Anum ;(* mean of cc's across areoles *)

In[•]:= McikM = Total[cikM] / Anum; (* mean of average ci's across areoles *)

In[•]:= dcikM = Total[dcik] / Anum; (* average dci across all areoles *)

In[•]:= Mgmk = AkGT / (McikM - McckM)
Out[•]=
        0.2

In[•]:= Mgiasck = AkGT / (3 (ciukM - McikM))
Out[•]=
        1.57031

In[•]:= MgmkErr = (gm - Mgmk) / gm;
        MgiasckErr = (giasc - Mgiasck) / giasc;
```

##### Inverse modeling of Ohmic avg ci, ciu, cc from true FM fed A averaged across leaf surface and true gm, giasc compared to areole mean quantities:<br>Expected to hold for all sims (Check) as products of areole specific properties with constants (gm, giasc) should be well-behaved.

```
In[•]:= MccAv = cc /. FindRoot[AkGT == Av, {cc, McckM}]
Out[•]=
        0.000193645

In[•]:= MciAv = MccAv + AkGT / gm
Out[•]=
        0.000311213

In[•]:= MciAVErr = 100 (McikM - MciAv) / McikM
Out[•]=
        0.128385

In[•]:= MciuAv = MciAv + AkGT / (3 giasc)
Out[•]=
        0.000316204
```

*In[•]:=*

```
MciuAvErr = 100 (ciukM - MciuAv) / ciukM
```

*Out[•]=*

```
0.126361
```

#### Ohmic gm inference based on current observed gias,c AkGT and inverted FM to get Ohmic cc (MccAv)

*In[•]:=*

```
Ogm = AkGT / (Oavgci - MccAv) (* Allows giasc to change in reponse to info about
   dci from zero net lower flux and so absorb error: expect compensates *)
```

*Out[•]=*

```
0.182777
```

#### Ohmic gm from Ocui and gias,c corrected back to ref state

*In[•]:=*

```
OgmRef = AkGT / (OavgciRef - MccAv) (* using ref state from
   first run should lead to large errors as distribution changes *)
```

*Out[•]=*

```
0.181611
```

#### Ohmic gm from cui walked up from cL and gias,c corrected back to ref state

*In[•]:=*

```
OgmCor = AkGT / (OavgciCor - MccAv)
```

*Out[•]=*

```
0.183365
```

#### Ohmic errors relative to true areole means: This comparison is valid if areole means behave well above

*In[•]:=*

```
ciAvgRefErr = 100 (MciAv - OavgciRef) / MciAv
   (* Percent error of average ci walked down from Ociu and ref giasc *)
```

*Out[•]=*

```
-3.82521
```

*In[•]:=*

```
ciAvgCorErr = 100 (MciAv - OavgciCor) / MciAv
   (* Percent error of average ci walked down from OciuCor and ref giasc *)
```

*Out[•]=*

```
-3.42716
```

*In[•]:=*

```
ciUErr =  100 (ciukM - Ocui) / ciukM
   (* Percent error of upper ci calculated gas ex vs true areole mean value *)
```

*Out[•]=*

```
-3.72216
```

*In[•]:=*

```
ciLErr = 100 (cilkM - Ocli) / cilkM
```

*Out[•]=*

```
-3.27568
```

```
In[•]:= ciUCorErr =
         100 (ciukM - OcuiCor) / ciukM (* Error in ciu walked up from clow with giascref *)
Out[•]=
        -3.33088

In[•]:= gsuErr = 100 (gsu - (1.6 AkGT / (cu - MciuAv))) / gsu /.
          cu → calist〚8〛 (* Percent error in gsu relative to value that gives correct
            Fm expected value in OHmic calculation: gsu is true average for surface,
           but as it is variable at areole level and A is too so the ratio of the
            averages misbehaves. Suppressing as not sure makes sense to show? *)
Out[•]=
        14.5407

In[•]:= gsuCorErr =
         100 (gsu - (1.6 AkGT / (cu - OcuiCor))) / gsu /. cu → calist〚8〛 (*error in inferenece
            of gsu based on correcting from lower surface with ref giasc *)
Out[•]=
        1.70046

In[•]:= NOdci = Odci / dcikM (* cui-clow relative to true mean areole dci *)
Out[•]=
        1.22156

In[•]:= OgmErr = 100 (gm - Ogm) / gm
Out[•]=
        8.6117

In[•]:= OgmRefErr = 100 (gm - OgmRef) / gm
Out[•]=
        9.19464

In[•]:= OgmCorErr = 100 (gm - OgmCor) / gm
Out[•]=
        8.31742

In[•]:= OgiascErr = 100 (giasc - Ogiasc) / giasc;
```

#### Plot A/ci results

```
In[•]:= fmcc = 10^-6 Table[10 i, {i, 1, 40}];

In[•]:= fmA = Av /. cc → fmcc;

In[•]:= fmAcc = Transpose[{fmcc, fmA}];
        fmAccP = ListPlot[fmAcc, PlotStyle → Black, Joined → True];
        (* True Farquhar model A/ci relation at areole scale *)

In[•]:= OciavgP = ListPlot[{{Oavgci, AkGT}}, PlotStyle → Purple]; (* find avg ci
         from PM and walking down from ciu using giasc from current state *)
```

```
In[•]:= OciavgPref = ListPlot[{{OavgciRef, AkGT}}, PlotStyle → Red];
        (* find avg ci from PM and walking down from ciu using
         a giascref from ref state and assuming does not change. *)

In[•]:= OavgciPCor = ListPlot[{{OavgciCor, AkGT}}, PlotStyle → Magenta];

In[•]:= OcuiCorP = ListPlot[{{OcuiCor, AkGT}}, PlotStyle → Orange];
        (* find ciu from PM and walking up from cil using giasc,ref from ref state. *)

In[•]:= OcuiP = ListPlot[{{Ocui, AkGT}}, PlotStyle → Blue]; (* gas x cui *)

In[•]:= McckMP = ListPlot[{{McckM, AkGT}}, PlotStyle → Green];
        (* Measured A vs actual mean areole average ci*)

In[•]:= MccAvP = ListPlot[{{MccAv, AkGT}}, PlotStyle → Black];
        (* Measured A vs FM Av inverse ci*)

In[•]:= Show[MccAvP, McckMP]
```

*Out[•]=*

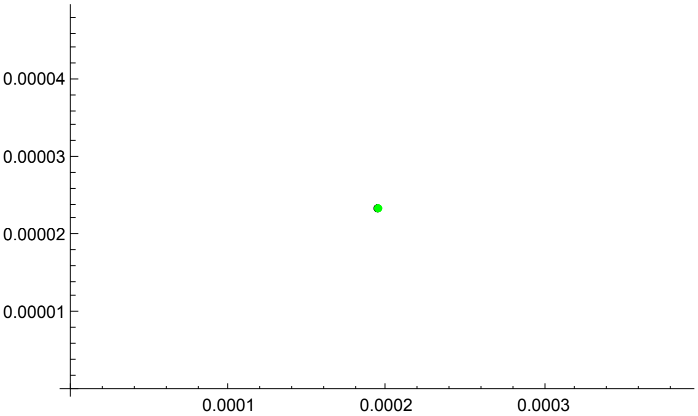


```
In[•]:= Show[fmAccP, OciavgP, OciavgPref, OcuiCorP, OcuiP, OavgciPCor, MccAvP]
```

*Out[•]=*

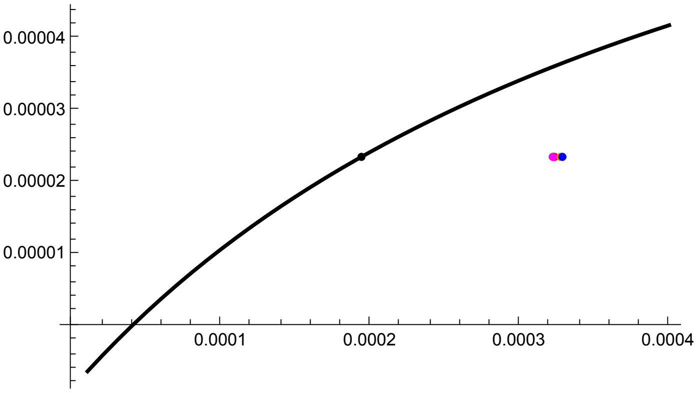


Scaled A/ci curves at areole scale: ‘acik’ is areole avg ci and A from solution so should follow FM; aciUk is ciU vs sum of upper and lower fluxes (should be equal to Aksol) but will show deviation from FM to extent lower fluxes non-zero.

```
In[•]:= Acik = Transpose[{10^6 cikM, 10^6 Aksol}];
        AciUk = Transpose[{10^6 ciUk, 10^6 Anum Aktot}];
        AUciUk = Transpose[{10^6 ciUk, 10^6 Anum AUksol}];

In[•]:= AcikP = ListPlot[Acik, PlotStyle → {Red, Thick}];

In[•]:= AciUkP = ListPlot[AciUk, PlotStyle → {Blue, Thick}];

In[•]:= AUciUkP = ListPlot[AUciUk,  PlotStyle → {Magenta, Thick}];

In[•]:= scfmAci = Transpose[{10^6 fmcc, 10^6 fmA}];
        scfmAciP = ListPlot[scfmAci, PlotStyle → {Black, Thick}, Joined → True];
        (* True Farquhar model A/ci relation at areole scale *)

In[•]:= scOciavgPref = ListPlot[{{10^6 OavgciRef, 10^6 AkGT}},
           PlotStyle → Red, PlotMarkers → "OpenMarkers"]; (* find avg ci
         from PM and walking down from ciu using a giasc from ref state  *)

In[•]:= scOcuiP = ListPlot[{{10^6 Ocui, 10^6 AkGT}},
           PlotStyle → Blue, PlotMarkers → "OpenMarkers"]; (* gas x cui *)
```

*In[•]:=*

```
Show[scfmAciP, AUciUkP, AciUkP, AcikP, scOcuiP,
 scOciavgPref, PlotRange → All, AxesOrigin → {0, 0},
 AxesStyle → Directive[Black, 28], ImageSize → 600, AspectRatio → 1]
```

*Out[•]=*

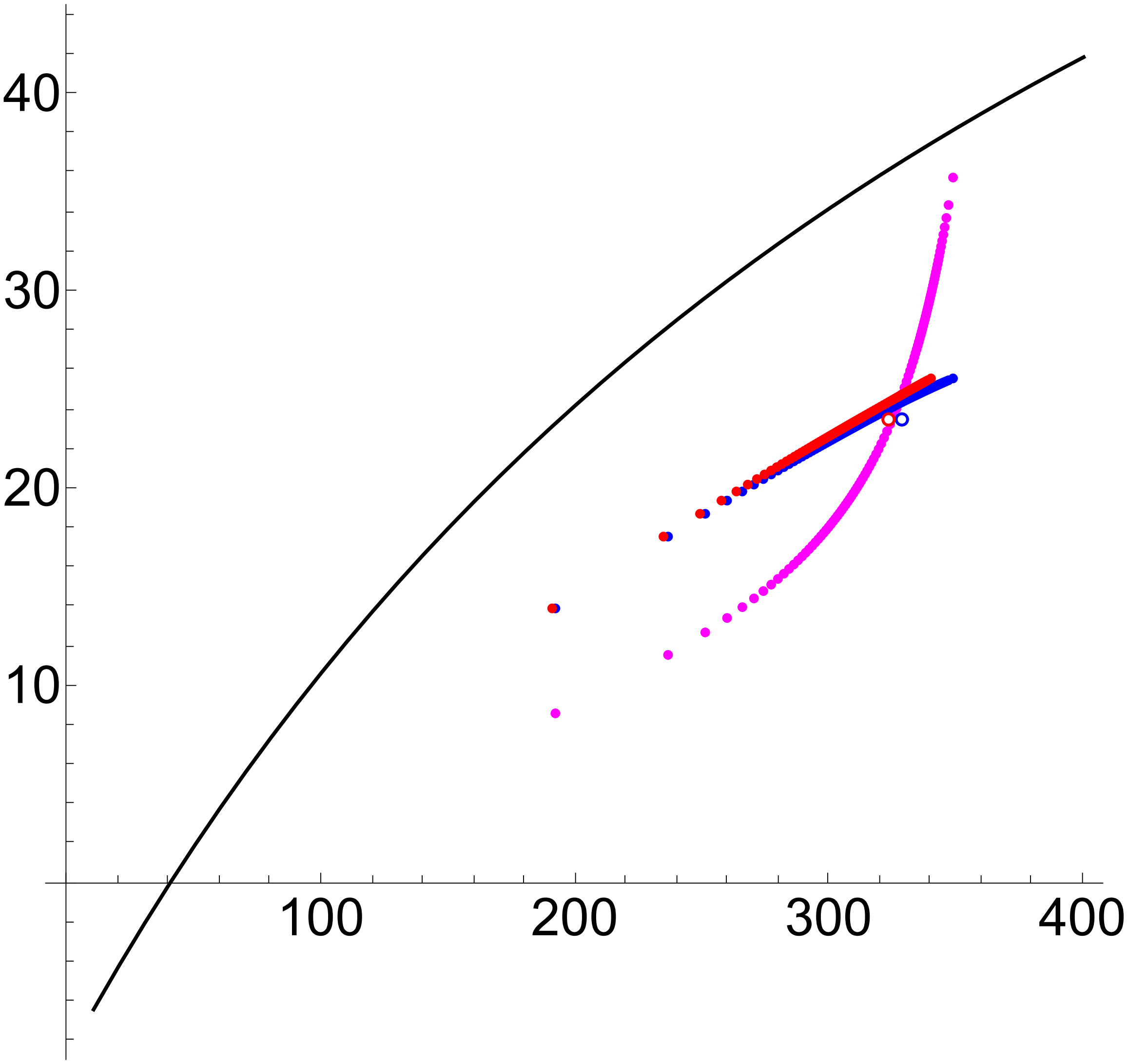


#### Build A Oci_avg curve from all solutions

*In[•]:=*

```
sol〚1〛;
```

*In[•]:=*

```
AllOcui = Table[0, Length[calist]];
AllOavgci = Table[0, Length[calist]];
AllAkGT = Table[0, Length[calist]];
```

In[•]:=

```
Do[ca = calist〚j〛;
 Aksol = Ak /. sol〚j〛 /. cu → calist〚j〛;
 fcsol = fc /. sol〚j〛 /. cu → calist〚j〛;
 ciUk = fcsol /. z → 0 /. cu → calist〚j〛;
 ciLk = fcsol /. z → L /. cu → calist〚j〛;
 clow = cl /. sol〚j〛 /. cu → calist〚j〛;
 AkGT = Total[Aksol] / Anum;
 Ocui = cu - 1.6 AkGT / gsu (* Ohmic upper ci*) /. cu → calist〚j〛;
 Oavgci = Ocui - AkGT / (3 Ogiasc);
 AllOcui〚j〛 = Ocui;
 AllOavgci〚j〛 = Oavgci;
 AllAkGT〚j〛 = AkGT;
 OAciu = Transpose[{AllOcui, AllAkGT}];
 OAciavg = Transpose[{AllOavgci, AllAkGT}], {j, 1, Length[calist]}]
```

In[•]:=

```
OAciavgP = ListPlot[OAciavg, PlotStyle → Red, Joined → True];
(* State 1 ref curve avg ci PM model and gasx cui *)
OAciuP = ListPlot[OAciu, PlotStyle → Blue, Joined → True];
(* State 1 ref curve gasx cui *)
```

Black line is Farquhar model and areole scale true relation, Red is gas ex A/ci based on Ohmic ci_avg using Ogiasc, Blue is Ohmic A/ciu.

In[•]:=

```
Show[OAciuP, fmAccP, OAciavgP, PlotRange → All]
```

Out[•]=

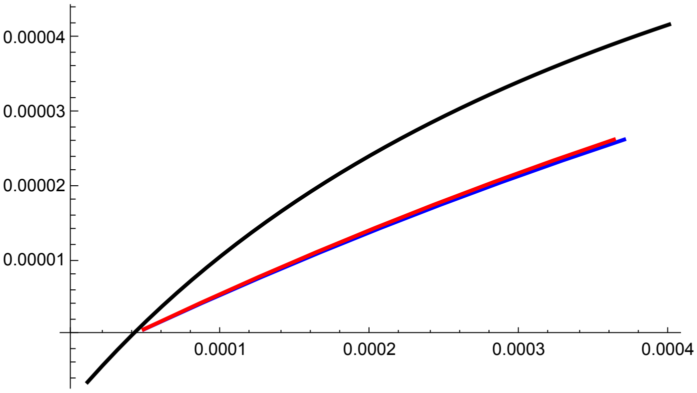



In[•]:=

```
Egs = gsu;
```

#### Accumulate Plots: avgciAciP and ciAciP are state 1 ref curves

*In[•]:=*

```
ToExpression["OAciavgP"<>ToString[Evaluate[State]]<>" = OAciavgP "];
(* Aci curve from state of choice RED *)
ToExpression["OAciuP"<>ToString[Evaluate[State]]<>" = OAciuP "];
(* Aciu curve from state of choice BLUE *)
ToExpression["fmAccP"<>ToString[Evaluate[State]]<>" = fmAccP "];
(* Aci curve Farquhar model for kth areole ci, BLACK *)
ToExpression["OciavgPref"<>ToString[Evaluate[State]]<>" = OciavgPref "];
(* Point data: A vs Ohmic(gas ex) avg ci calculated by Parkhurst
   model from Ocui and assuming giascref from state 1, RED *)
ToExpression["OciavgP"<>ToString[Evaluate[State]]<>" = OciavgP "];
(*Point data: A vs  Ohmic (gas ex) avg ci calculated
   by Parkhurst model all current state measurements, PURPLE *)
ToExpression["OavgciPCor"<>ToString[Evaluate[State]]<>" = OavgciPCor "];
(* Point data: A vs Ohmic(gas ex) avg ci calculated by Parkhurst
   model from OcuiCor and  giascref from state 1, MAGENTA *)
ToExpression["OcuiCorP"<>ToString[Evaluate[State]]<>" = OcuiCorP "]; (* Point
 data: A vs Ohmic (gas ex) upper  ci from giasc walking up from clow, Orange *)
ToExpression["OcuiP"<>ToString[Evaluate[State]]<>" = OcuiP "];
(*Point data: A vs  Ohmic (gas ex) upper  ci, BLUE *)
ToExpression["McckMP"<>ToString[Evaluate[State]]<>" = McckMP "];
(*Point data: A vs true mean areole avg ci, GREEN *)
ToExpression["MccAvP"<>ToString[Evaluate[State]]<>" = MccAvP "];
(*Point data: A vs FM Av inverse ci, BLACK *)
ToExpression["p"<>ToString[Evaluate[State]]<>" = p "];
(* Upper pdf distribution gs *)
ToExpression["pd"<>ToString[Evaluate[State]]<>" = pd "];
(* Lower pdf distribution gs *)
ToExpression["pu"<>ToString[Evaluate[State]]<>" = pu "];
(* Upper areole distribution gs *)
ToExpression["pl"<>ToString[Evaluate[State]]<>" = pl "];
(* Lower areole distribution gs *)
ToExpression["pT"<>ToString[Evaluate[State]]<>" = pT "];
(* Total areole distribution added in parallel gs
 for water loss CO2 gain  and not for inert gas transit *)
```

#### Accumulate Data

```
In[◦]:= ToExpression["gmd" <> ToString[Evaluate[State]] <> " = gmd "];
ToExpression["γtd" <> ToString[Evaluate[State]] <> " = γtd "];
ToExpression["Ogias" <> ToString[Evaluate[State]] <> " = Ogias "];
ToExpression["Ogiasc" <> ToString[Evaluate[State]] <> " = Ogiasc "];
ToExpression["OgiascErr" <> ToString[Evaluate[State]] <> " = OgiascErr "];
ToExpression["Odci" <> ToString[Evaluate[State]] <> " = Odci "];
ToExpression["gst" <> ToString[Evaluate[State]] <> " = gst "];
ToExpression["AkGT" <> ToString[Evaluate[State]] <> " = AkGT "];
ToExpression["Egs" <> ToString[Evaluate[State]] <> " = Egs "];
ToExpression["LFA" <> ToString[Evaluate[State]] <> " = LFA "];
ToExpression["LFAErr" <> ToString[Evaluate[State]] <> " = LFAErr "];
ToExpression["ciAvgRefErr" <> ToString[Evaluate[State]] <> " = ciAvgRefErr "];
ToExpression["ciAvgCorErr" <> ToString[Evaluate[State]] <> " = ciAvgCorErr "];
ToExpression["ciUErr" <> ToString[Evaluate[State]] <> " = ciUErr "];
ToExpression["ciLErr" <> ToString[Evaluate[State]] <> " = ciLErr "];
ToExpression["ciUCorErr" <> ToString[Evaluate[State]] <> " = ciUCorErr "];
ToExpression["gsuErr" <> ToString[Evaluate[State]] <> " = gsuErr "];
ToExpression["gsuCorErr" <> ToString[Evaluate[State]] <> " = gsuCorErr "];
ToExpression["NRMSEU" <> ToString[Evaluate[State]] <> " = NRMSEU "];
ToExpression["NRMSEL" <> ToString[Evaluate[State]] <> " = NRMSEL "];
ToExpression["RMSEU" <> ToString[Evaluate[State]] <> " = RMSEU "];
ToExpression["RMSEL" <> ToString[Evaluate[State]] <> " = RMSEL "];
ToExpression["NOdci" <> ToString[Evaluate[State]] <> " = NOdci "];
ToExpression["OgmErr" <> ToString[Evaluate[State]] <> " = OgmErr "];
ToExpression["OgmRefErr" <> ToString[Evaluate[State]] <> " = OgmRefErr "];
ToExpression["OgmCorErr" <> ToString[Evaluate[State]] <> " = OgmCorErr"];
ToExpression["MgmkErr" <> ToString[Evaluate[State]] <> " = MgmkErr "];
ToExpression["MgiasckErr" <> ToString[Evaluate[State]] <> " = MgiasckErr"];
```

### 5. Create bimodal distribution of stomatal conductances as function of instances on y axis

#### Specify upper and lower gs distributions (normalized to leaf area), alignment (1,0), and # of areoles for discretization (Anum)

*In[●]:=*

```
State = 5;
align = alignlist〚State〛;
(* set alighment to 1 for upper low matched to lower low gs,
or 0 for upper low matched to lower high gs *)
(* number of areoles *)
```

*In[●]:=*

```
ToExpression["γu=" <> "Dsu" <> ToString[Evaluate[State]]]
```

*Out[●]=*

$$1.32981\, e^{-22.2222\,(-0.8+x)^2} + 3.98942\, e^{-200.\,(-0.2+x)^2}$$

*In[●]:=*

```
ToExpression["γl=" <> "Dsl" <> ToString[Evaluate[State]]]
```

*Out[●]=*

$$1.32981\, e^{-22.2222\,(-0.8+x)^2} + 3.98942\, e^{-200.\,(-0.2+x)^2}$$

#### Find normalization condition: Laisk eq 4 such that y axis is proportion of all stomata/leaf area characterized by that conductance value given by the x axis

*In[●]:=*

$$\text{norm} = \text{Re}\left[\int_0^\infty \gamma u \, dx\right]$$

*Out[●]=*

0.999984

*In[●]:=*

```
γun = γu / norm
```

*Out[●]=*

$$1.00002 \left(1.32981\, e^{-22.2222\,(-0.8+x)^2} + 3.98942\, e^{-200.\,(-0.2+x)^2}\right)$$

*In[●]:=*

$$\text{Re}\left[\int_0^\infty \gamma un \, dx\right]$$

*Out[●]=*

1.

*In[•]:=*

```
p = Plot[γun, {x, 0, xrange}, PlotRange → All, PlotStyle → {clist〚State〛, Thick}]
```

*Out[•]=*

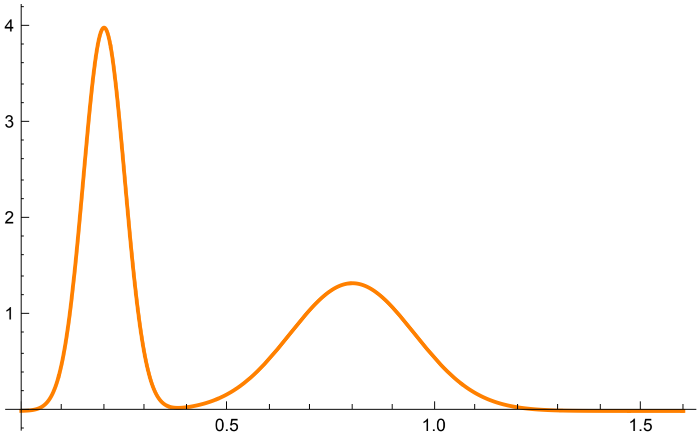


##### What is the mean values of this distribution of conductances?

*In[•]:=*

$$\text{gsu} = \text{Re}\left[\int_0^\infty \gamma\text{un}\; x \, dx\right]$$

*Out[•]=*

0.500008

#### Total Conductance two sides plus $\gamma$m (inert gas experiment): find apparent gias from inert gas experiment

##### Try to discretize gs; first find the bounding gs values from low to high that describe equal fractions of leaf area

*In[•]:=*

```
Clear[y]
```

*In[•]:=*

```
gint = Table[0, Anum];
```

*In[•]:=*

```
areole = Table[0, Anum];
```

*In[•]:=*

$$\text{Do}\Big[\text{sol} = \text{NSolve}\left[\int_0^y \gamma\text{un} \, dx == i / \text{Anum}, y, \text{Reals}\right];$$

```
 areole〚i〛 = i / Anum - (i - 1) / Anum;
 y = y /. sol;
 gint〚i〛 = y〚1〛;
 Clear[y], {i, 1, Anum - 1}]
```

*In[•]:=*

$$\text{SolL} = \text{NSolve}\left[\int_0^y \gamma\text{un} \, dx == .99999, y, \text{Reals}\right]$$

*Out[•]=*

{{y → 1.41612}}

*In[•]:=*

```
yL = y /. SolL
```

*Out[•]=*

```
{1.41612}
```

*In[•]:=*

```
gint〚Anum〛 = yL〚1〛
```

*Out[•]=*

```
1.41612
```

##### Find the average value of gs for each of these intervals

*In[•]:=*

```
gdisc = Table[0, Length[gint]];
```

*In[•]:=*

$$\text{gdisc}[\![1]\!] = \text{Re}\left[\int_0^{\text{gint}[\![1]\!]} \gamma\text{un}\, x\, dx\right]$$

*Out[•]=*

```
0.000791246
```

*In[•]:=*

$$\text{Do}\left[\text{gdisc}[\![i]\!] = \text{Re}\left[\int_{\text{gint}[\![i-1]\!]}^{\text{gint}[\![i]\!]} \gamma\text{un}\, x\, dx\right], \{i, 2, \text{Anum}\}\right]$$

##### gdisc are the average conductances for each equal area patch of areole (1/L): sum them up to find the global average (equal weights add to 1)

*In[•]:=*

$$\sum_{i=1}^{\text{Anum}} \text{gdisc}[\![i]\!]$$

*Out[•]=*

```
0.499994
```

---

#### Lower surface

##### Find normalization condition: Laisk eq 4 such that y axis is proportion of all stomata/leaf area characterized by that conductance value given by the x axis

*In[•]:=*

$$\text{norm} = \text{Re}\left[\int_0^{\infty} \gamma\text{l}\, dx\right]$$

*Out[•]=*

```
0.999984
```

*In[•]:=*

$$\gamma\text{ln} = \gamma\text{l} / \text{norm}$$

*Out[•]=*

$$1.00002 \left(1.32981\, e^{-22.2222\, (-0.8+x)^2} + 3.98942\, e^{-200.\, (-0.2+x)^2}\right)$$

*In[•]:=* $\text{Re}\left[\int_0^{\infty} \gamma\text{ln}\, dx\right]$

*Out[•]=*

1.

*In[•]:=*

```
pd = Plot[-γln, {x, 0, xrange}, PlotStyle → {clist〚State〛, Thick}, PlotRange → All]
```

*Out[•]=*

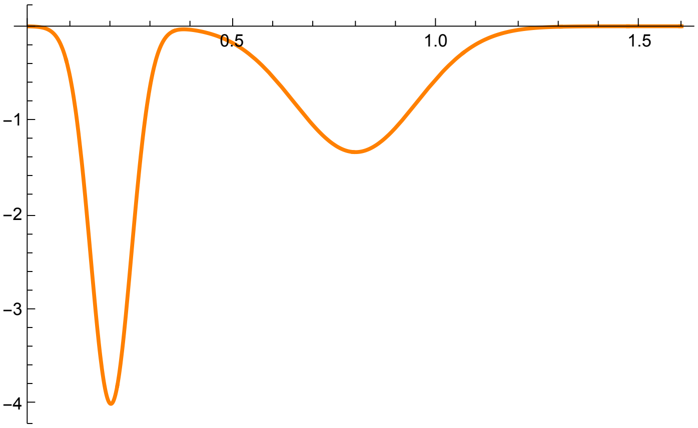


#### What is the mean values of this distribution of conductances?

*In[•]:=* $\text{gsl} = \text{Re}\left[\int_0^{\infty} \gamma\text{ln}\, x\, dx\right]$

*Out[•]=*

0.500008

#### Try to discretize gs; first find the bounding gs values from low to high that describe equal fractions of leaf area

*In[•]:=*

```
Clear[y]
```

*In[•]:=*

```
gintl = Table[0, Anum];
```

*In[•]:=*

```
areole = Table[0, Anum];
```

*In[•]:=* $\text{Do}\Big[\text{sol} = \text{NSolve}\left[\int_0^{y} \gamma\text{ln}\, dx == i / \text{Anum}, y, \text{Reals}\right];$

```
 areole〚i〛 = i / Anum - (i - 1) / Anum;
 y = y /. sol;
 gintl〚i〛 = y〚1〛;
 Clear[y], {i, 1, Anum - 1}]
```

*In[•]:=* $\text{SolL} = \text{NSolve}\left[\int_0^{y} \gamma\text{ln}\, dx == .99999, y, \text{Reals}\right]$

*Out[•]=*

{{y → 1.41612}}

*In[•]:=*
```
yL = y /. SolL
```

*Out[•]=*
```
{1.41612}
```

*In[•]:=*
```
gintl〚Anum〛 = yL〚1〛
```

*Out[•]=*
```
1.41612
```

#### Find the average value of gs for each of these intervals

*In[•]:=*
```
gdiscL = Table[0, Length[gint]];
```

*In[•]:=*
```
gdiscl = Table[0, Length[gint]];
```

*In[•]:=*

$$\text{gdiscL}[\![1]\!] = \text{Re}\left[\int_{0}^{\text{gintl}[\![1]\!]} \gamma\text{ln}\, x \, dx\right]$$

*Out[•]=*
```
0.000791246
```

*In[•]:=*

$$\text{Do}\left[\text{gdiscL}[\![i]\!] = \text{Re}\left[\int_{\text{gintl}[\![i-1]\!]}^{\text{gintl}[\![i]\!]} \gamma\text{ln}\, x \, dx\right], \{i, 2, \text{Anum}\}\right]$$

#### gdisc are the average conductances for each equal area patch of areole (1/L): sum them up to find the global average (equal weights add to 1)

*In[•]:=*

$$\sum_{i=1}^{\text{Anum}} \text{gdiscL}[\![i]\!]$$

*Out[•]=*
```
0.499994
```

#### Both gdisc gdiscL run low to high: To invert gdiscl for unaligned, or preserve order for aligned

*In[•]:=*
```
If[align ≠ 1, Do[gdiscl〚i + 1〛 = gdiscL〚Anum - i〛, {i, 0, Anum - 1}], gdiscl = gdiscL];
```

#### Find $\gamma$ta, the total true conductance of each areole as seen by an inert gas transiting across leaf

*In[•]:=*
```
γta = Table[0, Anum];
```

*In[•]:=*

$$\text{Do}\left[\gamma\text{ta}[\![i]\!] = \frac{1}{\frac{1}{\text{gdisc}[\![i]\!]} + \frac{\text{Anum}}{\gamma\text{m}} + \frac{1}{\text{gdiscl}[\![i]\!]}}, \{i, 1, \text{Anum}\}\right]$$

#### Sum total conductances of each areole in parallel across leaf to find total leaf conductance as for inert gas,<br>and also sum the stomatal (surface) conductances of each areole for each

##### surface, and then use these to find the conventional Ohmic definition of whole leaf gm [1/gm=1/gt-1/gsu-1/gsl], gmd (as opposed to the true value, γm):

*In[•]:=* $$\gamma td = \sum_{i=1}^{Anum} \gamma ta[\![i]\!] ;$$

*In[•]:=* $$gsu = \sum_{i=1}^{Anum} gdisc[\![i]\!] ;$$

*In[•]:=* $$gsl = \sum_{i=1}^{Anum} gdiscl[\![i]\!] ;$$

```
In[•]:= gst = 1 / (1 / gsu + 1 / gsl);
```

*In[•]:=* $$gmd = \frac{1}{\frac{1}{\gamma td} - \frac{1}{gsu} - \frac{1}{gsl}} ;$$

##### Plot areole by areole conductances: upper, lower total (in parallel for CO2 uptake, not inert gas transport)

```
In[•]:= pu = ListPlot[Anum * gdisc, PlotStyle → clist〚State〛];

In[•]:= pl = ListPlot[Anum * gdiscl, PlotStyle → clist〚State〛];

In[•]:= gdiscT = Table[0, Anum];

In[•]:= Do[gdiscT〚i〛 = Anum (gdisc〚i〛 + gdiscl〚i〛), {i, 1, Anum}]

In[•]:= pT = ListPlot[gdiscT, PlotStyle → clist〚State〛];
```

##### Describe normalized dispersion of areole conductances around mean for each surface

```
In[•]:= sqergsu = Table[0, Anum];
        sqergsl = Table[0, Anum];

In[•]:= Do[sqergsu〚i〛 = (Anum gdisc〚i〛 - gsu)^2, {i, 1, Anum}]

In[•]:= Do[sqergsl〚i〛 = (Anum gdiscl〚i〛 - gsl)^2, {i, 1, Anum}]

In[•]:= RMSEU = Sqrt[Total[sqergsu] / Anum];

In[•]:= RMSEL = Sqrt[Total[sqergsl] / Anum];

In[•]:= NRMSEU = RMSEU / gsu;
        NRMSEL = RMSEL / gsl;
```

#### Calculations of areole by areole A for Wong exp with net A

### from lower cuvette zero

As vcmax is scaled to whole leaf, need to solve each areole as if it were a whole leaf: gs is re-normalized to whole leaf by Anum, and when totaling Ak to find gas exchange observed value (whole leaf) divide total by Anum.
Two ways to solve:
1. For Wong exp, simultaneously fit co2 in lower cuvette ‘cl’ and all Ak subject to constraint that sum of all lower co2 fluxes “Alow’ is zero. Ak is areole assimilation, Alow and Ahigh are the co2 fluxes across lower and upper areole surfaces.
2. For cuvette with lower cl known.

Declare variables

```
In[•]:= Ak = Table[Symbol["A" <> ToString[i]], {i, Anum}];

In[•]:= Avk = Table[0, Length[Anum]];

In[•]:= solk = Table[0, Anum];
        ciUk = Table[0, Anum];
        ciLk = Table[0, Anum];
        AUk = Table[0, Anum];
        ALk = Table[0, Anum];
        At = Table[Atot, Length[Ak]];
        Aktot = Table[0, Anum];
        lowA = Table[0, Anum];
        highA = Table[0, Anum];
        avgc = Table[0, Anum];
        cck = Table[0, Anum];
        fc = Table[0, Anum];
        sol = Table[0, Length[calist]]

Out[•]=
        {0, 0, 0, 0, 0, 0, 0, 0, 0}
```

Create a table of areole solutions to be solved for individual Aks and cl given stomatal distributions and cu.

```
In[•]:= Do[fc〚i〛 = c[Anum gdisc〚i〛, Anum gdiscl〚i〛, Ak〚i〛], {i, 1, Anum}]
        (* At this point Ak is a list of variables A1,A2...A100 *)

In[•]:= fc;
```

#### Find expressions from avg ci for cc,k to feed into Farquhar model to find areole specific A (Ak)

In[•]:= $\text{avgc} = \frac{1}{L} \int_0^L \text{fc} \, dz;$

```
In[•]:= cck = avgc - Ak / gm;
```

#### Find expressions for fluxes of CO2 from each areole as functions of Ak and cl

In[•]:= $\text{lowA} = - \frac{\phi \, \text{cD}}{1.6 \, \tau} \, \partial_z \, \text{fc} \; /. \; z \to L;$

In[•]:= $\text{highA} = - \frac{\phi \, \text{cD}}{1.6 \, \tau} \, \partial_z \, \text{fc} \; /. \; z \to 0;$

#### Find expressions for Farquhar model A for each areole Avk from avg ci expressions as functions of Ak and cl and start equation list with constraint all lower fluxes sum to zero

```
In[•]:= Avk = Av /. cc → cck;

In[•]:= EQlist = Table[0, Anum + 1];

In[•]:= EQlist〚1〛 = Total[lowA] == 0;

In[•]:= EQlist;
```

#### Add equalities between Farquhar model total assimilation per areole ‘Avk’ and total flux across upper and lower surfaces ‘highA-lowA’ (note sign convention: lower out is positive)

```
In[•]:= Do[ EQlist〚i + 1〛 = Avk〚i〛 == highA〚i〛 - lowA〚i〛, {i, 1, Anum}]
        seeds = Table[0, Anum + 1];

In[•]:= seeds〚1〛 = Transpose[{cl, cu}];

In[•]:= Aseed = Transpose[{Ak, At}];

In[•]:= Do[seeds〚i + 1〛 = Aseed〚i〛, {i, 1, Anum}];
```

#### Find solution to system for areole specific Ak and cl by equating all lower fluxes to zero<br>Loop through all ca values for A/ci curve, setting cu to ca and then solving system and building table of solutions for each ca.

```
In[•]:= seeds;
```

```
In[•]:= Do[ca = calist〚j〛;
         EQlistcu = EQlist /. cu → calist〚j〛;
         seedscu = seeds /. cu → calist〚j〛;
         sol〚j〛 = FindRoot[EQlistcu, seedscu, MaxIterations → 200], {j, 1, Length[calist]}]
```

##### Pull out particular solutions at ca=400 ‘calist[[8]]’ for all areole assimilation rates ‘Ak’ and and all areole ci gradients ‘fc.’

```
In[•]:= Aksol = Ak /. sol〚8〛 /. cu → calist〚8〛;

In[•]:= fcsol = fc /. sol〚8〛 /. cu → calist〚8〛;
```

##### Find upper and lower ci cl

```
In[•]:= ciUk = fcsol /. z → 0 /. cu → calist〚8〛;

In[•]:= ciLk = fcsol /. z → L /. cu → calist〚8〛;

In[•]:= clow = cl /. sol〚8〛 /. cu → calist〚8〛;

In[•]:= dcik = (ciUk - ciLk); (* dci for each areole *)
```

##### Find areole scale fluxes (pos is inward: sum for each leaf surface and add for total A) from cu=400 sol

```
In[•]:= Do[AUk〚i〛 = gdisc〚i〛/1.6 (cu - ciUk〚i〛), {i, 1, Anum}]

In[•]:= Do[ALk〚i〛 = gdiscl〚i〛/1.6 (clow - ciLk〚i〛), {i, 1, Anum}]

In[•]:= Do[Aktot〚i〛 = AUk〚i〛 + ALk〚i〛 /. cu → calist〚8〛, {i, 1, Anum}]
```

#### Check solution conserves CO2

##### Find average ci and cc in each individual areole

```
In[•]:= cikM = avgc /. sol〚8〛 /. cu → calist〚8〛;
        cckM = cikM - Aksol / gm;
```

##### Find A for each areole based on avg cc and Av Farquhar model (should match Ak as used avg cc to drive areole model)

```
In[•]:= AvkMcc = 10^6 Av /. cc → cckM /. cu → calist〚8〛; (* areole scale Farquhar model *)
```

##### Find totals at leaf level for different representations of total A

```
In[•]:= 10^6 Total[Aksol] / Anum (* Areole  solutions for Ak *)
Out[•]=
        22.7304

In[•]:= 10^6 Total[Aktot] (* Sum upper and lower CO2 fluxes for each areole *)
Out[•]=
        22.7304

In[•]:= Total[AvkMcc] / Anum
         (* Areole scale Farquahr model mean, should be exactly Aktot *)
Out[•]=
        22.7304

In[•]:= 10^6 Av /. cc → Total[cckM] / Anum
           (* Farquhar model inverted at leaf scale based on average areole mean ci *)
Out[•]=
        22.8091
```

##### Check upper and lower individual areole fluxes of CO2: ‘LFA’ is total absolute fluxes from lower surface as index of how out of EQ ind areoles are.

```
In[•]:= AUksol = Table[0, Anum];
        ALksol = Table[0, Anum];
        Do[AUksol⟦i⟧ = gdisc⟦i⟧/1.6 (cu - ciUk⟦i⟧) /. cu → calist⟦8⟧, {i, 1, Anum}];
        Do[ALksol⟦i⟧ = gdiscl⟦i⟧/1.6 (clow - ciLk⟦i⟧), {i, 1, Anum}];
        AUksol 10^6 Anum ;(* areole lfuxes expressed as leaf area fluxes umol *)
        ALksol 10^6 Anum ;(* areaole fluxes expressed as leaf area fluxes umol *)
        (AUksol + ALksol) 10^6 Anum;
        Total[ALksol];
        (* Expected value zero as total lead area flux across lower surface *)
        LFA = Total[Abs[ALksol]] 10^6;
        (* total leaf area absolute flux across lwoer surface*)

In[•]:= LFAErr = 100 LFA / (Total[(AUksol + ALksol)] 10^6 )
Out[•]=
        23.3374
```

#### Find Ohmic Equivalent terms as observed by gas exchange, or as corrected by giascref  from prior

experiment (O_Ref) or giascRef and walked up from CiL==CL (O_Cor).

Note that nice to show that 1D average Ohmic framework holds for calculations that involve avg c co2 concentrations, homogenous conductances (giasc, gm) even if A non-homogenous?

That is, if ciu=cu-A/gsu is broken and ciu not equal to mean areole ciu Mciuk, does Mciavg=Mciuk-AkGT/3 giasc? Or, does InvFM(MAk)=Mcck=Mciuk-MAk(1/(3 giasc)+1/gm)? In Words: Does inverse model of mean A give a cc equal to the mean cc across all areoles, and is this equal to the mean ciu across all areoles expected from the drop in Co2 from mean A and true gias,c and gm?

```
In[•]:= AkGT = Total[Aktot];
        (* Gas ex measures total CO2 flux into leaf: for some experiments lower
           is net zero so this represents total CO2 into upper surface *)
```

Ohmic model ci,u based on observed upper surface gx (AkGT, gsu)

```
In[•]:= Ocui = cu - 1.6 AkGT / gsu /. cu → calist〚8〛
Out[•]=
        0.000327262
```

Ohmic ci,l based on zero lower net flux

```
In[•]:= Ocli = clow ;(* Ohmic lower ci*)
```

#### Delta ci from Ohmic models

```
In[•]:= Odci = Ocui - Ocli; (*Ohmic delta ci through leaf*)
```

#### Find Ohmic gias in water units from Parkhurst model of ci with uptake from one surface

```
In[•]:= ORiasc = 2 Odci / AkGT (* Ohmic IAS Res to co2 based on Parkhurst idea that for
            homogeneous uptake through thickness avg co2 mol travels half distance *)
Out[•]=
        0.879593

In[•]:= Ogiasc = 1 / ORiasc (* compare to giasc *)
Out[•]=
        1.13689

In[•]:= ORias = ORiasc / 1.6 (* Ohmic IAS Res to H2O*)
Out[•]=
        0.549746

In[•]:= Ogias = 1 / ORias (* Ohmic gias for water, compare to gias *)
Out[•]=
        1.81902

In[•]:= Oavgci = Ocui - AkGT / (3 Ogiasc)
Out[•]=
        0.000320597
```

#### Ohmic average ci and cui computed using ‘true’ reference giasc

#### State 1 only: Set giascref value to current giasc

```
In[•]:= OgiascRef = If[State == 1, Ogiasc, OgiascRef] (* Set ref value for remaining sims *)
Out[•]=
        1.48689

In[•]:= OcuiCor = clow + AkGT / (2 OgiascRef)
           (* Ohmic upper ci 'corrected' for unsat with reference state Ogiasc *)
Out[•]=
        0.000324909

In[•]:= OavgciRef = Ocui - AkGT / (3 OgiascRef) (* Ohmic avg ci
            using a giascref measured in first state and assumed constant *)
Out[•]=
        0.000322166
```

```
In[•]:= OavgciCor = OcuiCor - AkGT / (3 OgiascRef)
            (* Ohmic avg ci 'corrected' for unsat with reference state giasc *)
Out[•]=
        0.000319813
```

#### Areole (true) ci measures and aggregates (mean across areoles ))

```
In[•]:= ciukM = Total[ciUk] / Anum;

In[•]:= cilkM = Total[ciLk] / Anum;

In[•]:= McckM = Total[cckM] / Anum ;(* mean of cc's across areoles *)

In[•]:= McikM = Total[cikM] / Anum; (* mean of average ci's across areoles *)

In[•]:= dcikM = Total[dcik] / Anum; (* average dci across all areoles *)

In[•]:= Mgmk = AkGT / (McikM - McckM)
Out[•]=
        0.2

In[•]:= Mgiasck = AkGT / (3 (ciukM - McikM))
Out[•]=
        1.57031

In[•]:= MgmkErr = (gm - Mgmk) / gm;
        MgiasckErr = (giasc - Mgiasck) / giasc;
```

##### Inverse modeling of Ohmic avg ci, ciu, cc from true FM fed A averaged across leaf surface and true gm, giasc compared to areole mean quantities:<br>Expected to hold for all sims (Check) as products of areole specific properties with constants (gm, giasc) should be well-behaved.

```
In[•]:= MccAv = cc /. FindRoot[AkGT == Av, {cc, McckM}]
Out[•]=
        0.000187021

In[•]:= MciAv = MccAv + AkGT / gm
Out[•]=
        0.000300674

In[•]:= MciAVErr = 100 (McikM - MciAv) / McikM
Out[•]=
        0.218885

In[•]:= MciuAv = MciAv + AkGT / (3 giasc)
Out[•]=
        0.000305499
```

```
In[●]:= MciuAvErr = 100 (ciukM - MciuAv) / ciukM
Out[●]=
        0.215435
```

#### Ohmic gm inference based on current observed gias,c AkGT and inverted FM to get Ohmic cc (MccAv)

```
In[●]:= Ogm = AkGT / (Oavgci - MccAv) (* Allows giasc to change in reponse to info about
           dci from zero net lower flux and so absorb error: expect compensates *)
Out[●]=
        0.170169
```

#### Ohmic gm from Ocui and gias,c corrected back to ref state

```
In[●]:= OgmRef = AkGT / (OavgciRef - MccAv) (* using ref state from
           first run should lead to large errors as distribution changes *)
Out[●]=
        0.168193
```

#### Ohmic gm from cui walked up from cL and gias,c corrected back to ref state

```
In[●]:= OgmCor = AkGT / (OavgciCor - MccAv)
Out[●]=
        0.171174
```

#### Ohmic errors relative to true areole means: This comparison is valid if areole means behave well above

```
In[●]:= ciAvgRefErr = 100 (MciAv - OavgciRef) / MciAv
           (* Percent error of average ci walked down from Ociu and ref giasc *)
Out[●]=
        -7.14808

In[●]:= ciAvgCorErr = 100 (MciAv - OavgciCor) / MciAv
           (* Percent error of average ci walked down from OciuCor and ref giasc *)
Out[●]=
        -6.36545

In[●]:= ciUErr = 100 (ciukM - Ocui) / ciukM
           (* Percent error of upper ci calculated gas ex vs true areole mean value *)
Out[●]=
        -6.89301

In[●]:= ciLErr = 100 (cilkM - Ocli) / cilkM
Out[●]=
        -6.13685
```

*In[•]:=*
```
ciUCorErr =
 100 (ciukM - OcuiCor) / ciukM (* Error in ciu walked up from clow with giascref *)
```

*Out[•]=*
```
-6.1244
```

*In[•]:=*
```
gsuErr = 100 (gsu - (1.6 AkGT / (cu - MciuAv))) / gsu /.
  cu → calist〚8〛 (* Percent error in gsu relative to
    value that gives ciu expected from inverse Fm in OHmic
    calculation: gsu is true average for surface, but as it is variable at
    areole level and A is too so the ratio of the averages misbehaves.  *)
```

*Out[•]=*
```
23.0294
```

*In[•]:=*
```
gsuCorErr =
 100 (gsu - (1.6 AkGT / (cu - OcuiCor))) / gsu /. cu → calist〚8〛 (*error in inferenece
    of gsu based on correcting from lower surface with ref giasc *)
```

*Out[•]=*
```
3.13373
```

*In[•]:=*
```
NOdci = Odci / dcikM (* cui-clow relative to true mean areole dci *)
```

*Out[•]=*
```
1.38124
```

*In[•]:=*
```
OgmErr = 100 (gm - Ogm) / gm
```

*Out[•]=*
```
14.9156
```

*In[•]:=*
```
OgmRefErr = 100 (gm - OgmRef) / gm
```

*Out[•]=*
```
15.9033
```

*In[•]:=*
```
OgmCorErr = 100 (gm - OgmCor) / gm
```

*Out[•]=*
```
14.413
```

*In[•]:=*
```
OgiascErr = 100 (giasc - Ogiasc) / giasc;
```

#### Plot A/ci results

*In[•]:=*
```
fmcc = 10^-6 Table[10 i, {i, 1, 40}];
```

*In[•]:=*
```
fmA = Av /. cc → fmcc;
```

*In[•]:=*
```
fmAcc = Transpose[{fmcc, fmA}];
fmAccP = ListPlot[fmAcc, PlotStyle → Black, Joined → True];
(* True Farquhar model A/ci relation at areole scale *)
```

*In[•]:=*
```
OciavgP = ListPlot[{{Oavgci, AkGT}}, PlotStyle → Purple]; (* find avg ci
 from PM and walking down from ciu using giasc from current state *)
```

In[•]:=

```
OciavgPref = ListPlot[{{OavgciRef, AkGT}}, PlotStyle → Red];
(* find avg ci from PM and walking down from ciu using
 a giascref from ref state and assuming does not change. *)
```

In[•]:=

```
OavgciPCor = ListPlot[{{OavgciCor, AkGT}}, PlotStyle → Magenta];
```

In[•]:=

```
OcuiCorP = ListPlot[{{OcuiCor, AkGT}}, PlotStyle → Orange];
(* find ciu from PM and walking up from cil using giasc,ref from ref state. *)
```

In[•]:=

```
OcuiP = ListPlot[{{Ocui, AkGT}}, PlotStyle → Blue]; (* gas x cui *)
```

In[•]:=

```
McckMP = ListPlot[{{McckM, AkGT}}, PlotStyle → Green];
(* Measured A vs actual mean areole average ci*)
```

In[•]:=

```
MccAvP = ListPlot[{{MccAv, AkGT}}, PlotStyle → Black];
(* Measured A vs FM Av inverse ci*)
```

In[•]:=

```
Show[MccAvP, McckMP]
```

Out[•]=

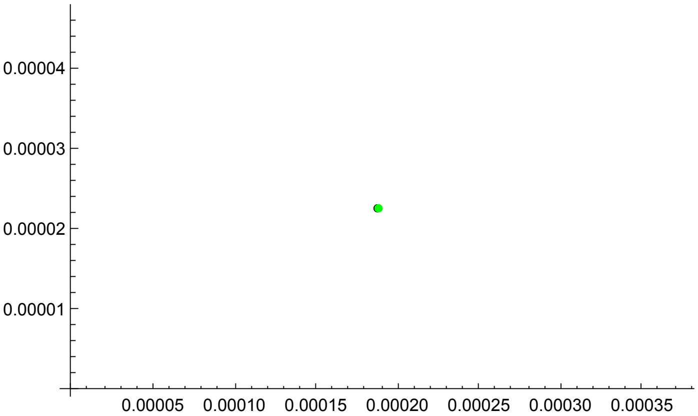


In[•]:=

```
Show[fmAccP, OciavgP, OciavgPref, OcuiCorP, OcuiP, OavgciPCor, MccAvP]
```

Out[•]=

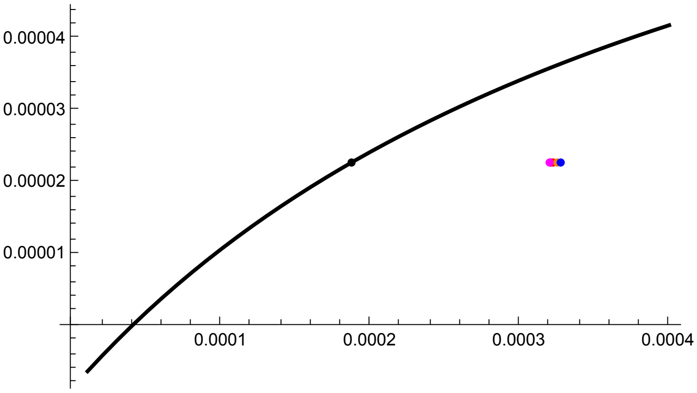


Scaled A/ci curves at areole scale: ‘acik’ is areole avg ci and A from solution so should follow FM; aciUk is ciU vs sum of upper and lower fluxes (should be equal to Aksol) but will show deviation from FM to extent lower fluxes non-zero.

```
In[•]:= Acik = Transpose[{10^6 cikM, 10^6 Aksol}];
        AciUk = Transpose[{10^6 ciUk, 10^6 Anum Aktot}];
        AUciUk = Transpose[{10^6 ciUk, 10^6 Anum AUksol}];

In[•]:= AcikP = ListPlot[Acik, PlotStyle → {Red, Thick}];

In[•]:= AciUkP = ListPlot[AciUk, PlotStyle → {Blue, Thick}];

In[•]:= AUciUkP = ListPlot[AUciUk,  PlotStyle → {Magenta, Thick}];

In[•]:= scfmAci = Transpose[{10^6 fmcc, 10^6 fmA}];
        scfmAciP = ListPlot[scfmAci, PlotStyle → {Black, Thick}, Joined → True];
        (* True Farquhar model A/ci relation at areole scale *)

In[•]:= scOciavgPref = ListPlot[{{10^6 OavgciRef, 10^6 AkGT}},
           PlotStyle → Red, PlotMarkers → "OpenMarkers"]; (* find avg ci
         from PM and walking down from ciu using a giasc from ref state  *)

In[•]:= scOcuiP = ListPlot[{{10^6 Ocui, 10^6 AkGT}},
           PlotStyle → Blue, PlotMarkers → "OpenMarkers"]; (* gas x cui *)
```

*In[•]:=*

```
Show[scfmAciP, AUciUkP, AciUkP, AcikP, scOcuiP,
 scOciavgPref, PlotRange → All, AxesOrigin → {0, 0},
 AxesStyle → Directive[Black, 28], ImageSize → 600, AspectRatio → 1]
```

*Out[•]=*

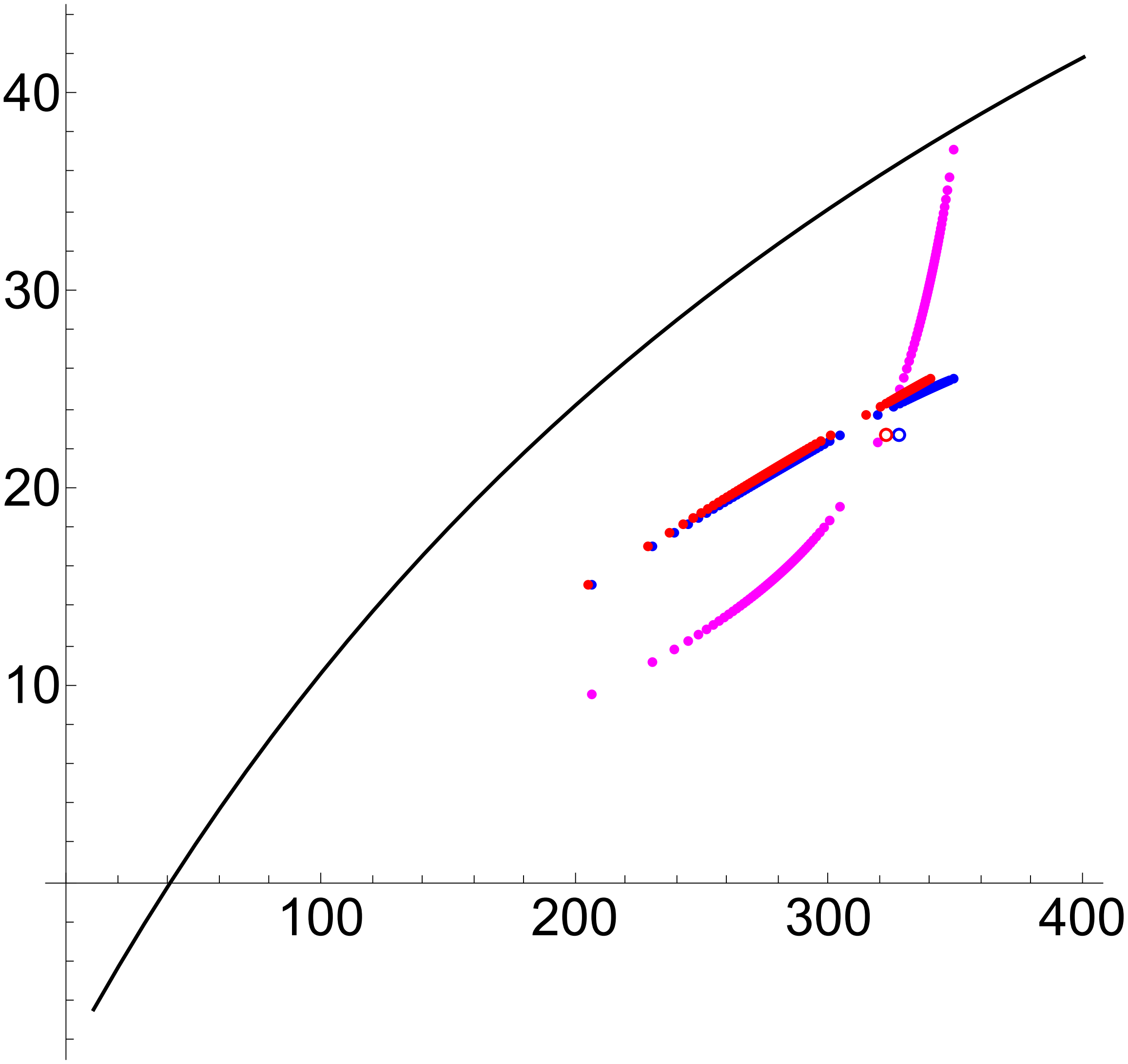


#### Build A Oci_avg curve from all solutions

*In[•]:=*

```
sol〚1〛;
```

*In[•]:=*

```
AllOcui = Table[0, Length[calist]];
AllOavgci = Table[0, Length[calist]];
AllAkGT = Table[0, Length[calist]];
```

*In[•]:=*

```
Do[ca = calist〚j〛;
 Aksol = Ak /. sol〚j〛 /. cu → calist〚j〛;
 fcsol = fc /. sol〚j〛 /. cu → calist〚j〛;
 ciUk = fcsol /. z → 0 /. cu → calist〚j〛;
 ciLk = fcsol /. z → L /. cu → calist〚j〛;
 clow = cl /. sol〚j〛 /. cu → calist〚j〛;
 AkGT = Total[Aksol] / Anum;
 Ocui = cu - 1.6 AkGT / gsu (* Ohmic upper ci*) /. cu → calist〚j〛;
 Oavgci = Ocui - AkGT / (3 Ogiasc);
 AllOcui〚j〛 = Ocui;
 AllOavgci〚j〛 = Oavgci;
 AllAkGT〚j〛 = AkGT;
 OAciu = Transpose[{AllOcui, AllAkGT}];
 OAciavg = Transpose[{AllOavgci, AllAkGT}], {j, 1, Length[calist]}]
```

*In[•]:=*

```
OAciavgP = ListPlot[OAciavg, PlotStyle → Red, Joined → True];
(* State 1 ref curve avg ci PM model and gasx cui *)
OAciuP = ListPlot[OAciu, PlotStyle → Blue, Joined → True];
(* State 1 ref curve gasx cui *)
```

Black line is Farquhar model and areole scale true relation, Red is gas ex A/ci based on Ohmic ci_avg using Ogiasc, Blue is Ohmic A/ciu.

*In[•]:=*

```
Show[OAciuP, fmAccP, OAciavgP, PlotRange → All]
```

*Out[•]=*

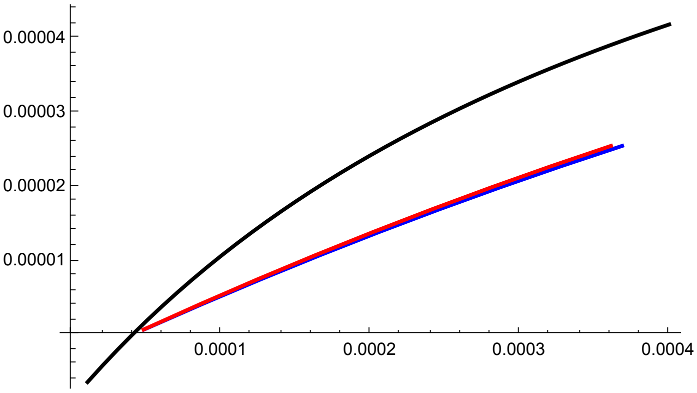


*In[•]:=*

```
Egs = gsu;
```

#### Accumulate Plots: avgciAciP and ciAciP are state 1 ref curves

In[•]:=

```
ToExpression["OAciavgP" <> ToString[Evaluate[State]] <> " = OAciavgP "];
(* Aci curve from state of choice RED *)
ToExpression["OAciuP" <> ToString[Evaluate[State]] <> " = OAciuP "];
(* Aciu curve from state of choice BLUE *)
ToExpression["fmAccP" <> ToString[Evaluate[State]] <> " = fmAccP "];
(* Aci curve Farquhar model for kth areole ci, BLACK *)
ToExpression["OciavgPref" <> ToString[Evaluate[State]] <> " = OciavgPref "];
(* Point data: A vs Ohmic(gas ex) avg ci calculated by Parkhurst
   model from Ocui and assuming giascref from state 1, RED *)
ToExpression["OciavgP" <> ToString[Evaluate[State]] <> " = OciavgP "];
(*Point data: A vs  Ohmic (gas ex) avg ci calculated
   by Parkhurst model all current state measurements, PURPLE *)
ToExpression["OavgciPCor" <> ToString[Evaluate[State]] <> " = OavgciPCor "];
(* Point data: A vs Ohmic(gas ex) avg ci calculated by Parkhurst
   model from OcuiCor and  giascref from state 1, MAGENTA *)
ToExpression["OcuiCorP" <> ToString[Evaluate[State]] <> " = OcuiCorP "]; (* Point
 data: A vs Ohmic (gas ex) upper  ci from giasc walking up from clow, Orange *)
ToExpression["OcuiP" <> ToString[Evaluate[State]] <> " = OcuiP "];
(*Point data: A vs  Ohmic (gas ex) upper  ci, BLUE *)
ToExpression["McckMP" <> ToString[Evaluate[State]] <> " = McckMP "];
(*Point data: A vs true mean areole avg ci, GREEN *)
ToExpression["MccAvP" <> ToString[Evaluate[State]] <> " = MccAvP "];
(*Point data: A vs FM Av inverse ci, BLACK *)
ToExpression["p" <> ToString[Evaluate[State]] <> " = p "];
(* Upper pdf distribution gs *)
ToExpression["pd" <> ToString[Evaluate[State]] <> " = pd "];
(* Lower pdf distribution gs *)
ToExpression["pu" <> ToString[Evaluate[State]] <> " = pu "];
(* Upper areole distribution gs *)
ToExpression["pl" <> ToString[Evaluate[State]] <> " = pl "];
(* Lower areole distribution gs *)
ToExpression["pT" <> ToString[Evaluate[State]] <> " = pT "];
(* Total areole distribution added in parallel gs
 for water loss CO2 gain  and not for inert gas transit *)
```

#### Accumulate Data

*In[•]:=*

```
ToExpression["gmd" <> ToString[Evaluate[State]] <> " = gmd "];
ToExpression["γtd" <> ToString[Evaluate[State]] <> " = γtd "];
ToExpression["Ogias" <> ToString[Evaluate[State]] <> " = Ogias "];
ToExpression["Ogiasc" <> ToString[Evaluate[State]] <> " = Ogiasc "];
ToExpression["OgiascErr" <> ToString[Evaluate[State]] <> " = OgiascErr "];
ToExpression["Odci" <> ToString[Evaluate[State]] <> " = Odci "];
ToExpression["gst" <> ToString[Evaluate[State]] <> " = gst "];
ToExpression["AkGT" <> ToString[Evaluate[State]] <> " = AkGT "];
ToExpression["Egs" <> ToString[Evaluate[State]] <> " = Egs "];
ToExpression["LFA" <> ToString[Evaluate[State]] <> " = LFA "];
ToExpression["LFAErr" <> ToString[Evaluate[State]] <> " = LFAErr "];
ToExpression["ciAvgRefErr" <> ToString[Evaluate[State]] <> " = ciAvgRefErr "];
ToExpression["ciAvgCorErr" <> ToString[Evaluate[State]] <> " = ciAvgCorErr "];
ToExpression["ciUErr" <> ToString[Evaluate[State]] <> " = ciUErr "];
ToExpression["ciLErr" <> ToString[Evaluate[State]] <> " = ciLErr "];
ToExpression["ciUCorErr" <> ToString[Evaluate[State]] <> " = ciUCorErr "];
ToExpression["gsuErr" <> ToString[Evaluate[State]] <> " = gsuErr "];
ToExpression["gsuCorErr" <> ToString[Evaluate[State]] <> " = gsuCorErr "];
ToExpression["NRMSEU" <> ToString[Evaluate[State]] <> " = NRMSEU "];
ToExpression["NRMSEL" <> ToString[Evaluate[State]] <> " = NRMSEL "];
ToExpression["RMSEU" <> ToString[Evaluate[State]] <> " = RMSEU "];
ToExpression["RMSEL" <> ToString[Evaluate[State]] <> " = RMSEL "];
ToExpression["NOdci" <> ToString[Evaluate[State]] <> " = NOdci "];
ToExpression["OgmErr" <> ToString[Evaluate[State]] <> " = OgmErr "];
ToExpression["OgmRefErr" <> ToString[Evaluate[State]] <> " = OgmRefErr "];
ToExpression["OgmCorErr" <> ToString[Evaluate[State]] <> " = OgmCorErr"];
ToExpression["MgmkErr" <> ToString[Evaluate[State]] <> " = MgmkErr "];
ToExpression["MgiasckErr" <> ToString[Evaluate[State]] <> " = MgiasckErr"];
```

### 6. Create bimodal distribution of stomatal conductances as function of instances on y axis

#### Specify upper and lower gs distributions (normalized to leaf area), alignment (1,0), and # of areoles for discretization (Anum)

*In[•]:=*

```
State = 6;
align = alignlist〚State〛;
(* set alighment to 1 for upper low matched to lower low gs,
or 0 for upper low matched to lower high gs *)
(* number of areoles *)
```

*In[•]:=*

```
ToExpression["γu=" <> "Dsu" <> ToString[Evaluate[State]]]
```

*Out[•]=*

$$1.32981\, e^{-22.2222\,(-0.85+x)^2} + 6.64904\, e^{-555.556\,(-0.1+x)^2}$$

*In[•]:=*

```
ToExpression["γl=" <> "Dsl" <> ToString[Evaluate[State]]]
```

*Out[•]=*

$$1.32981\, e^{-22.2222\,(-0.85+x)^2} + 6.64904\, e^{-555.556\,(-0.1+x)^2}$$

#### Find normalization condition: Laisk eq 4 such that y axis is proportion of all stomata/leaf area characterized by that conductance value given by the x axis

*In[•]:=*

$$\text{norm} = \text{Re}\left[\int_0^\infty \gamma u \, dx\right]$$

*Out[•]=*

0.999785

*In[•]:=*

$$\gamma un = \gamma u / \text{norm}$$

*Out[•]=*

$$1.00021 \left(1.32981\, e^{-22.2222\,(-0.85+x)^2} + 6.64904\, e^{-555.556\,(-0.1+x)^2}\right)$$

*In[•]:=*

$$\text{Re}\left[\int_0^\infty \gamma un \, dx\right]$$

*Out[•]=*

1.

*In[●]:=*

```
p = Plot[γun, {x, 0, xrange}, PlotRange → All, PlotStyle → {clist〚State〛, Thick}]
```

*Out[●]=*

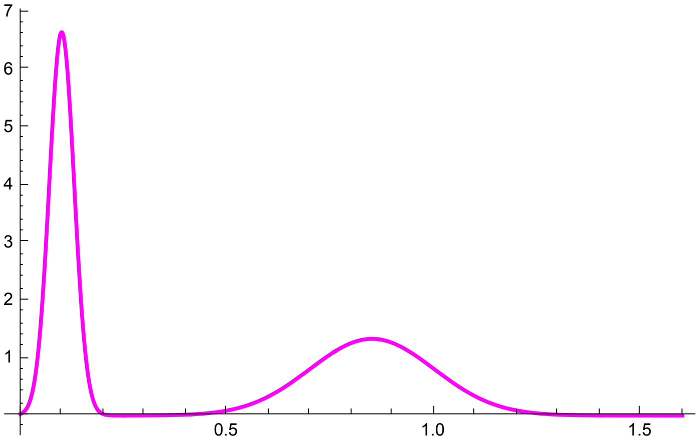


##### What is the mean values of this distribution of conductances?

*In[●]:=*

$$\text{gsu} = \text{Re}\left[\int_0^{\infty} \gamma\text{un}\; x \, dx\right]$$

*Out[●]=*

```
0.475104
```

#### Total Conductance two sides plus $\gamma$m (inert gas experiment): find apparent gias from inert gas experiment

##### Try to discretize gs; first find the bounding gs values from low to high that describe equal fractions of leaf area

*In[●]:=*

```
Clear[y]
```

*In[●]:=*

```
gint = Table[0, Anum];
```

*In[●]:=*

```
areole = Table[0, Anum];
```

*In[●]:=*

$$\text{Do}\Big[\text{sol} = \text{NSolve}\left[\int_0^{y} \gamma\text{un} \, dx == i / \text{Anum}, y, \text{Reals}\right];$$

```
 areole〚i〛 = i / Anum - (i - 1) / Anum;
 y = y /. sol;
 gint〚i〛 = y〚1〛;
 Clear[y], {i, 1, Anum - 1}]
```

*In[●]:=*

$$\text{SolL} = \text{NSolve}\left[\int_0^{y} \gamma\text{un} \, dx == .99999, y, \text{Reals}\right]$$

*Out[●]=*

```
{{y → 1.46613}}
```

*In[•]:=*

```
yL = y /. SolL
```

*Out[•]=*

```
{1.46613}
```

*In[•]:=*

```
gint〚Anum〛 = yL〚1〛
```

*Out[•]=*

```
1.46613
```

##### Find the average value of gs for each of these intervals

*In[•]:=*

```
gdisc = Table[0, Length[gint]];
```

*In[•]:=*

$$\text{gdisc}[\![1]\!] = \text{Re}\left[\int_{0}^{\text{gint}[\![1]\!]} \gamma\text{un}\; x \, dx\right]$$

*Out[•]=*

```
0.000283651
```

*In[•]:=*

$$\text{Do}\left[\text{gdisc}[\![i]\!] = \text{Re}\left[\int_{\text{gint}[\![i-1]\!]}^{\text{gint}[\![i]\!]} \gamma\text{un}\; x \, dx\right], \{i, 2, \text{Anum}\}\right]$$

##### gdisc are the average conductances for each equal area patch of areole (1/L): sum them up to find the global average (equal weights add to 1)

*In[•]:=*

$$\sum_{i=1}^{\text{Anum}} \text{gdisc}[\![i]\!]$$

*Out[•]=*

```
0.475089
```

---

#### Lower surface

##### Find normalization condition: Laisk eq 4 such that y axis is proportion of all stomata/leaf area characterized by that conductance value given by the x axis

*In[•]:=*

$$\text{norm} = \text{Re}\left[\int_{0}^{\infty} \gamma\text{l} \, dx\right]$$

*Out[•]=*

```
0.999785
```

*In[•]:=*

$$\gamma\text{ln} = \gamma\text{l} / \text{norm}$$

*Out[•]=*

$$1.00021 \left(1.32981\, e^{-22.2222\,(-0.85+x)^2} + 6.64904\, e^{-555.556\,(-0.1+x)^2}\right)$$

*In[•]:=* $\mathbf{Re}\left[\int_0^{\infty} \gamma\mathrm{ln}\, dx\right]$

*Out[•]=*

1.

*In[•]:=*

```
pd = Plot[-γln, {x, 0, xrange}, PlotStyle → {clist〚State〛, Thick}, PlotRange → All]
```

*Out[•]=*

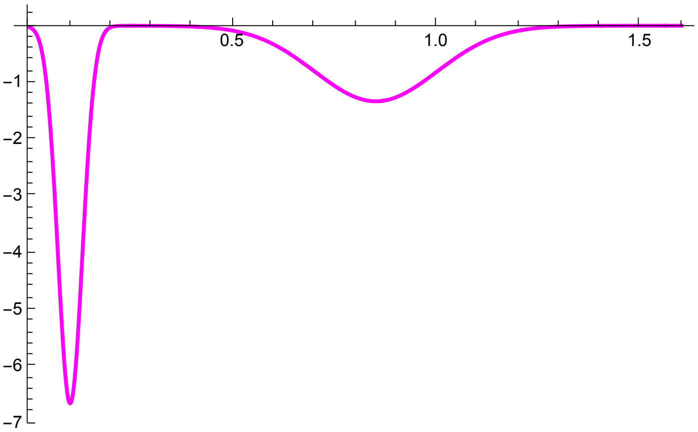


#### What is the mean values of this distribution of conductances?

*In[•]:=* $\mathrm{gsl} = \mathrm{Re}\left[\int_0^{\infty} \gamma\mathrm{ln}\; x\, dx\right]$

*Out[•]=*

0.475104

#### Try to discretize gs; first find the bounding gs values from low to high that describe equal fractions of leaf area

*In[•]:=*

```
Clear[y]
```

*In[•]:=*

```
gintl = Table[0, Anum];
```

*In[•]:=*

```
areole = Table[0, Anum];
```

*In[•]:=*

```
Do[sol = NSolve[∫_0^y γln ⅆx == i / Anum, y, Reals];
 areole〚i〛 = i / Anum - (i - 1) / Anum;
 y = y /. sol;
 gintl〚i〛 = y〚1〛;
 Clear[y], {i, 1, Anum - 1}]
```

*In[•]:=* $\mathrm{SolL} = \mathrm{NSolve}\left[\int_0^{y} \gamma\mathrm{ln}\, dx == .99999, y, \mathrm{Reals}\right]$

*Out[•]=*

```
{{y → 1.46613}}
```

*In[•]:=*

```
yL = y /. SolL
```

*Out[•]=*

```
{1.46613}
```

*In[•]:=*

```
gintl〚Anum〛 = yL〚1〛
```

*Out[•]=*

```
1.46613
```

Find the average value of gs for each of these intervals

*In[•]:=*

```
gdiscL = Table[0, Length[gint]];
```

*In[•]:=*

```
gdiscl = Table[0, Length[gint]];
```

*In[•]:=*

$$\text{gdiscL}[\![1]\!] = \text{Re}\left[\int_{0}^{\text{gintl}[\![1]\!]} \gamma\text{ln x}\, dx\right]$$

*Out[•]=*

```
0.000283651
```

*In[•]:=*

$$\text{Do}\left[\text{gdiscL}[\![i]\!] = \text{Re}\left[\int_{\text{gintl}[\![i-1]\!]}^{\text{gintl}[\![i]\!]} \gamma\text{ln x}\, dx\right], \{i, 2, \text{Anum}\}\right]$$

gdisc are the average conductances for each equal area patch of areole (1/L): sum them up to find the global average (equal weights add to 1)

*In[•]:=*

$$\sum_{i=1}^{\text{Anum}} \text{gdiscL}[\![i]\!]$$

*Out[•]=*

```
0.475089
```

Both gdisc gdiscL run low to high: To invert gdiscl for unaligned, or preserve order for aligned

*In[•]:=*

```
If[align ≠ 1, Do[gdiscl〚i + 1〛 = gdiscL〚Anum - i〛, {i, 0, Anum - 1}], gdiscl = gdiscL];
```

Find $\gamma$ta, the total true conductance of each areole as seen by an inert gas transiting across leaf

*In[•]:=*

```
γta = Table[0, Anum];
```

*In[•]:=*

$$\text{Do}\left[\gamma\text{ta}[\![i]\!] = \frac{1}{\frac{1}{\text{gdisc}[\![i]\!]} + \frac{\text{Anum}}{\gamma\text{m}} + \frac{1}{\text{gdiscl}[\![i]\!]}}, \{i, 1, \text{Anum}\}\right]$$

Sum total conductances of each areole in parallel across leaf to find total leaf conductance as for inert gas,
and also sum the stomatal (surface) conductances of each areole for each

##### surface, and then use these to find the conventional Ohmic definition of whole leaf gm [1/gm=1/gt-1/gsu-1/gsl], gmd (as opposed to the true value, γm):

*In[•]:=* $$\gamma td = \sum_{i=1}^{Anum} \gamma ta[\![i]\!] ;$$

*In[•]:=* $$gsu = \sum_{i=1}^{Anum} gdisc[\![i]\!] ;$$

*In[•]:=* $$gsl = \sum_{i=1}^{Anum} gdiscl[\![i]\!] ;$$

```
In[•]:= gst = 1 / (1 / gsu + 1 / gsl);
```

*In[•]:=* $$gmd = \frac{1}{\frac{1}{\gamma td} - \frac{1}{gsu} - \frac{1}{gsl}} ;$$

##### Plot areole by areole conductances: upper, lower total (in parallel for CO2 uptake, not inert gas transport)

```
In[•]:= pu = ListPlot[Anum * gdisc, PlotStyle → clist〚State〛];

In[•]:= pl = ListPlot[Anum * gdiscl, PlotStyle → clist〚State〛];

In[•]:= gdiscT = Table[0, Anum];

In[•]:= Do[gdiscT〚i〛 = Anum (gdisc〚i〛 + gdiscl〚i〛), {i, 1, Anum}]

In[•]:= pT = ListPlot[gdiscT, PlotStyle → clist〚State〛];
```

##### Describe normalized dispersion of areole conductances around mean for each surface

```
In[•]:= sqergsu = Table[0, Anum];
        sqergsl = Table[0, Anum];

In[•]:= Do[sqergsu〚i〛 = (Anum gdisc〚i〛 - gsu)^2, {i, 1, Anum}]

In[•]:= Do[sqergsl〚i〛 = (Anum gdiscl〚i〛 - gsl)^2, {i, 1, Anum}]

In[•]:= RMSEU = Sqrt[Total[sqergsu] / Anum];

In[•]:= RMSEL = Sqrt[Total[sqergsl] / Anum];

In[•]:= NRMSEU = RMSEU / gsu;
        NRMSEL = RMSEL / gsl;
```

---

#### Calculations of areole by areole A for Wong exp with net A

### from lower cuvette zero

As vcmax is scaled to whole leaf, need to solve each areole as if it were a whole leaf: gs is re-normalized to whole leaf by Anum, and when totaling Ak to find gas exchange observed value (whole leaf) divide total by Anum.
Two ways to solve:
1. For Wong exp, simultaneously fit co2 in lower cuvette ‘cl’ and all Ak subject to constraint that sum of all lower co2 fluxes “Alow’ is zero. Ak is areole assimilation, Alow and Ahigh are the co2 fluxes across lower and upper areole surfaces.
2. For cuvette with lower cl known.

Declare variables

```
In[•]:= Ak = Table[Symbol["A" <> ToString[i]], {i, Anum}];

In[•]:= Avk = Table[0, Length[Anum]];

In[•]:= solk = Table[0, Anum];
        ciUk = Table[0, Anum];
        ciLk = Table[0, Anum];
        AUk = Table[0, Anum];
        ALk = Table[0, Anum];
        At = Table[Atot, Length[Ak]];
        Aktot = Table[0, Anum];
        lowA = Table[0, Anum];
        highA = Table[0, Anum];
        avgc = Table[0, Anum];
        cck = Table[0, Anum];
        fc = Table[0, Anum];
        sol = Table[0, Length[calist]]

Out[•]=
        {0, 0, 0, 0, 0, 0, 0, 0, 0}
```

Create a table of areole solutions to be solved for individual Aks and cl given stomatal distributions and cu.

```
In[•]:= Do[fc〚i〛 = c[Anum gdisc〚i〛, Anum gdiscl〚i〛, Ak〚i〛], {i, 1, Anum}]
        (* At this point Ak is a list of variables A1,A2...A100 *)

In[•]:= fc;
```

#### Find expressions from avg ci for cc,k to feed into Farquhar model to find areole specific A (Ak)

*In[•]:=* $\text{avgc} = \frac{1}{L} \int_0^L \text{fc} \, dz;$

```
In[•]:= cck = avgc - Ak / gm;
```

#### Find expressions for fluxes of CO2 from each areole as functions of Ak and cl

*In[•]:=* $\text{lowA} = - \frac{\phi \, \text{cD}}{1.6 \, \tau} \, \partial_z \, \text{fc} \; /. \; z \to L;$

*In[•]:=* $\text{highA} = - \frac{\phi \, \text{cD}}{1.6 \, \tau} \, \partial_z \, \text{fc} \; /. \; z \to 0;$

#### Find expressions for Farquhar model A for each areole Avk from avg ci expressions as functions of Ak and cl and start equation list with constraint all lower fluxes sum to zero

```
In[•]:= Avk = Av /. cc → cck;

In[•]:= EQlist = Table[0, Anum + 1];

In[•]:= EQlist〚1〛 = Total[lowA] == 0;

In[•]:= EQlist;
```

#### Add equalities between Farquhar model total assimilation per areole ‘Avk’ and total flux across upper and lower surfaces ‘highA-lowA’ (note sign convention: lower out is positive)

```
In[•]:= Do[ EQlist〚i + 1〛 = Avk〚i〛 == highA〚i〛 - lowA〚i〛, {i, 1, Anum}]
        seeds = Table[0, Anum + 1];

In[•]:= seeds〚1〛 = Transpose[{cl, cu}];

In[•]:= Aseed = Transpose[{Ak, At}];

In[•]:= Do[seeds〚i + 1〛 = Aseed〚i〛, {i, 1, Anum}];
```

#### Find solution to system for areole specific Ak and cl by equating all lower fluxes to zero
Loop through all ca values for A/ci curve, setting cu to ca and then solving system and building table of solutions for each ca.

```
In[•]:= seeds;
```

```
In[•]:= Do[ca = calist〚j〛;
          EQlistcu = EQlist /. cu → calist〚j〛;
          seedscu = seeds /. cu → calist〚j〛;
          sol〚j〛 = FindRoot[EQlistcu, seedscu, MaxIterations → 200], {j, 1, Length[calist]}]
```

##### Pull out particular solutions at ca=400 ‘calist[[8]]’ for all areole assimilation rates ‘Ak’ and and all areole ci gradients ‘fc.’

```
In[•]:= Aksol = Ak /. sol〚8〛 /. cu → calist〚8〛;

In[•]:= fcsol = fc /. sol〚8〛 /. cu → calist〚8〛;
```

##### Find upper and lower ci cl

```
In[•]:= ciUk = fcsol /. z → 0 /. cu → calist〚8〛;

In[•]:= ciLk = fcsol /. z → L /. cu → calist〚8〛;

In[•]:= clow = cl /. sol〚8〛 /. cu → calist〚8〛;

In[•]:= dcik = (ciUk - ciLk); (* dci for each areole *)
```

##### Find areole scale fluxes (pos is inward: sum for each leaf surface and add for total A) from cu=400 sol

```
In[•]:= Do[AUk〚i〛 = gdisc〚i〛/1.6 (cu - ciUk〚i〛), {i, 1, Anum}]

In[•]:= Do[ALk〚i〛 = gdiscl〚i〛/1.6 (clow - ciLk〚i〛), {i, 1, Anum}]

In[•]:= Do[Aktot〚i〛 = AUk〚i〛 + ALk〚i〛 /. cu → calist〚8〛, {i, 1, Anum}]
```

#### Check solution conserves CO2

##### Find average ci and cc in each individual areole

```
In[•]:= cikM = avgc /. sol〚8〛 /. cu → calist〚8〛;
        cckM = cikM - Aksol / gm;
```

##### Find A for each areole based on avg cc and Av Farquhar model (should match Ak as used avg cc to drive areole model)

```
In[•]:= AvkMcc = 10^6 Av /. cc → cckM /. cu → calist〚8〛; (* areole scale Farquhar model *)
```

##### Find totals at leaf level for different representations of total A

*In[•]:=*

```
10^6 Total[Aksol] / Anum (* Areole  solutions for Ak *)
```

*Out[•]=*

```
20.7621
```

*In[•]:=*

```
10^6 Total[Aktot] (* Sum upper and lower CO2 fluxes for each areole *)
```

*Out[•]=*

```
20.7621
```

*In[•]:=*

```
Total[AvkMcc] / Anum
 (* Areole scale Farquahr model mean, should be exactly Aktot *)
```

*Out[•]=*

```
20.7621
```

*In[•]:=*

```
10^6 Av /. cc → Total[cckM] / Anum
   (* Farquhar model inverted at leaf scale based on average areole mean ci *)
```

*Out[•]=*

```
21.0339
```

##### Check upper and lower individual areole fluxes of CO2: ‘LFA’ is total absolute fluxes from lower surface as index of how out of EQ ind areoles are.

*In[•]:=*

```
AUksol = Table[0, Anum];
ALksol = Table[0, Anum];
Do[AUksol⟦i⟧ = gdisc⟦i⟧/1.6 (cu - ciUk⟦i⟧) /. cu → calist⟦8⟧, {i, 1, Anum}];
Do[ALksol⟦i⟧ = gdiscl⟦i⟧/1.6 (clow - ciLk⟦i⟧), {i, 1, Anum}];
AUksol 10^6 Anum;
ALksol 10^6 Anum;
(AUksol + ALksol) 10^6 Anum;
Total[ALksol] (* Expected value zero *)
LFA = Total[Abs[ALksol]] 10^6
```

*Out[•]=*

$7.6233 \times 10^{-21}$

*Out[•]=*

```
5.72369
```

*In[•]:=*

```
LFAErr = 100 LFA / (Total[(AUksol + ALksol)] 10^6 )
```

*Out[•]=*

```
27.568
```

#### Find Ohmic Equivalent terms as observed by gas

exchange, or as corrected by giascref from prior experiment (O_Ref) or giascRef and walked up from CiL==CL (O_Cor).

Note that nice to show that 1D average Ohmic framework holds for calculations that involve avg c co2 concentrations, homogenous conductances (giasc, gm) even if A non-homogenous?

That is, if ciu=cu-A/gsu is broken and ciu not equal to mean areole ciu Mciuk, does Mciavg=Mciuk-AkGT/3 giasc? Or, does InvFM(MAk)=Mcck=Mciuk-MAk(1/(3 giasc)+1/gm)? In Words: Does inverse model of mean A give a cc equal to the mean cc across all areoles, and is this equal to the mean ciu across all areoles expected from the drop in Co2 from mean A and true gias,c and gm?

```
In[•]:= AkGT = Total[Aktot];
        (* Gas ex measures total CO2 flux into leaf: for some experiments lower
           is net zero aso thia represents total CO2 into upper surface *)
```

Ohmic model ci,u based on observed upper surface gx (AkGT, gsu)

```
In[•]:= Ocui = cu - 1.6 AkGT / gsu /. cu → calist〚8〛
Out[•]=
        0.000330077
```

Ohmic ci,l based on zero lower net flux

```
In[•]:= Ocli = clow ;(* Ohmic lower ci*)
```

#### Delta ci from Ohmic models

```
In[•]:= Odci = Ocui - Ocli; (*Ohmic delta ci through leaf*)
```

#### Find Ohmic gias in water units from Parkhurst model of ci with uptake from one surface

```
In[•]:= ORiasc = 2 Odci / AkGT (* Ohmic IAS Res to co2 based on Parkhurst idea that for
     homogeneous uptake through thickness avg co2 mol travels half distance *)
Out[•]=
        1.04775

In[•]:= Ogiasc = 1 / ORiasc (* compare to giasc *)
Out[•]=
        0.954425

In[•]:= ORias = ORiasc / 1.6 (* Ohmic IAS Res to H2O*)
Out[•]=
        0.654845

In[•]:= Ogias = 1 / ORias (* Ohmic gias for water, compare to gias *)
Out[•]=
        1.52708

In[•]:= Oavgci = Ocui - AkGT / (3 Ogiasc)
Out[•]=
        0.000322826
```

#### Ohmic average ci and cui computed using ‘true’ reference giasc

#### State 1 only: Set giascref value to current giasc

```
In[•]:= OgiascRef = If[State == 1, Ogiasc, OgiascRef] (* Set ref value for remaining sims *)
Out[•]=
        1.48689

In[•]:= OcuiCor = clow + AkGT / (2 OgiascRef)
    (* Ohmic upper ci 'corrected' for unsat with reference state Ogiasc *)
Out[•]=
        0.000326182

In[•]:= OavgciRef = Ocui - AkGT / (3 OgiascRef) (* Ohmic avg ci
     using a giascref measured in first state and assumed constant *)
Out[•]=
        0.000325423
```

```
In[•]:= OavgciCor = OcuiCor - AkGT / (3 OgiascRef)
          (* Ohmic avg ci 'corrected' for unsat with reference state giasc *)
Out[•]=
        0.000321528
```

#### Areole (true) ci measures and aggregates (mean across areoles ))

```
In[•]:= ciukM = Total[ciUk] / Anum;

In[•]:= cilkM = Total[ciLk] / Anum;

In[•]:= McckM = Total[cckM] / Anum ;(* mean of cc's across areoles *)

In[•]:= McikM = Total[cikM] / Anum; (* mean of average ci's across areoles *)

In[•]:= dcikM = Total[dcik] / Anum; (* average dci across all areoles *)

In[•]:= Mgmk = AkGT / (McikM - McckM)
Out[•]=
        0.2

In[•]:= Mgiasck = AkGT / (3 (ciukM - McikM))
Out[•]=
        1.57031

In[•]:= MgmkErr = (gm - Mgmk) / gm;
        MgiasckErr = (giasc - Mgiasck) / giasc;
```

##### Inverse modeling of Ohmic avg ci, ciu, cc from true FM fed A averaged across leaf surface and true gm, giasc compared to areole mean quantities:<br>Expected to hold for all sims (Check) as products of areole specific properties with constants (gm, giasc) should be well-behaved.

```
In[•]:= MccAv = cc /. FindRoot[AkGT == Av, {cc, McckM}]
Out[•]=
        0.000170955

In[•]:= MciAv = MccAv + AkGT / gm
Out[•]=
        0.000274765

In[•]:= MciAVErr = 100 (McikM - MciAv) / McikM
Out[•]=
        0.783749

In[•]:= MciuAv = MciAv + AkGT / (3 giasc)
Out[•]=
        0.000279172
```

```
In[•]:= MciuAvErr = 100 (ciukM - MciuAv) / ciukM
Out[•]=
        0.771472
```

#### Ohmic gm inference based on current observed gias,c AkGT and inverted FM to get Ohmic cc (MccAv)

```
In[•]:= Ogm = AkGT / (Oavgci - MccAv) (* Allows giasc to change in reponse to info about
            dci from zero net lower flux and so absorb error: expect compensates *)
Out[•]=
        0.136708
```

#### Ohmic gm from Ocui and gias,c corrected back to ref state

```
In[•]:= OgmRef = AkGT / (OavgciRef - MccAv) (* using ref state from
            first run should lead to large errors as distribution changes *)
Out[•]=
        0.13441
```

#### Ohmic gm from cui walked up from cL and gias,c corrected back to ref state

```
In[•]:= OgmCor = AkGT / (OavgciCor - MccAv)
Out[•]=
        0.137887
```

#### Ohmic errors relative to true areole means: This comparison is valid if areole means behave well above

```
In[•]:= ciAvgRefErr = 100 (MciAv - OavgciRef) / MciAv
            (* Percent error of average ci walked down from Ociu and ref giasc *)
Out[•]=
        -18.4368

In[•]:= ciAvgCorErr = 100 (MciAv - OavgciCor) / MciAv
            (* Percent error of average ci walked down from OciuCor and ref giasc *)
Out[•]=
        -17.0192

In[•]:= ciUErr =  100 (ciukM - Ocui) / ciukM
            (* Percent error of upper ci calculated gas ex vs true areole mean value *)
Out[•]=
        -17.3221

In[•]:= ciLErr = 100 (cilkM - Ocli) / cilkM
Out[•]=
        -16.1862
```

In[•]:=
```
ciUCorErr =
 100 (ciukM - OcuiCor) / ciukM (* Error in ciu walked up from clow with giascref *)
```

Out[•]=
```
-15.9377
```

In[•]:=
```
gsuErr = 100 (gsu - (1.6 AkGT / (cu - MciuAv))) / gsu /.
  cu → calist〚8〛 (* Percent error in gsu relative to value that gives correct
    Fm expected value in OHmic calculation: gsu is true average for surface,
   but as it is variable at areole level and A is too so the ratio of the
    averages misbehaves. Suppressing as not sure makes sense to show? *)
```

Out[•]=
```
42.1303
```

In[•]:=
```
gsuCorErr =
 100 (gsu - (1.6 AkGT / (cu - OcuiCor))) / gsu /. cu → calist〚8〛 (*error in inferenece
    of gsu based on correcting from lower surface with ref giasc *)
```

Out[•]=
```
5.2766
```

In[•]:=
```
NOdci = Odci / dcikM (* cui-clow relative to true mean areole dci *)
```

Out[•]=
```
1.6453
```

In[•]:=
```
OgmErr = 100 (gm - Ogm) / gm
```

Out[•]=
```
31.6459
```

In[•]:=
```
OgmRefErr = 100 (gm - OgmRef) / gm
```

Out[•]=
```
32.7949
```

In[•]:=
```
OgmCorErr = 100 (gm - OgmCor) / gm
```

Out[•]=
```
31.0565
```

In[•]:=
```
OgiascErr = 100 (giasc - Ogiasc) / giasc;
```

#### Plot A/ci results

In[•]:=
```
fmcc = 10^-6 Table[10 i, {i, 1, 40}];
```

In[•]:=
```
fmA = Av /. cc → fmcc;
```

In[•]:=
```
fmAcc = Transpose[{fmcc, fmA}];
fmAccP = ListPlot[fmAcc, PlotStyle → Black, Joined → True];
(* True Farquhar model A/ci relation at areole scale *)
```

In[•]:=
```
OciavgP = ListPlot[{{Oavgci, AkGT}}, PlotStyle → Purple]; (* find avg ci
 from PM and walking down from ciu using giasc from current state *)
```

In[•]:=
```
OciavgPref = ListPlot[{{OavgciRef, AkGT}}, PlotStyle → Red];
(* find avg ci from PM and walking down from ciu using
 a giascref from ref state and assuming does not change. *)
```

In[•]:=
```
OavgciPCor = ListPlot[{{OavgciCor, AkGT}}, PlotStyle → Magenta];
```

In[•]:=
```
OcuiCorP = ListPlot[{{OcuiCor, AkGT}}, PlotStyle → Orange];
(* find ciu from PM and walking up from cil using giasc,ref from ref state. *)
```

In[•]:=
```
OcuiP = ListPlot[{{Ocui, AkGT}}, PlotStyle → Blue]; (* gas x cui *)
```

In[•]:=
```
McckMP = ListPlot[{{McckM, AkGT}}, PlotStyle → Green];
(* Measured A vs actual mean areole average ci*)
```

In[•]:=
```
MccAvP = ListPlot[{{MccAv, AkGT}}, PlotStyle → Black];
(* Measured A vs FM Av inverse ci*)
```

In[•]:=
```
Show[MccAvP, McckMP]
```

Out[•]=

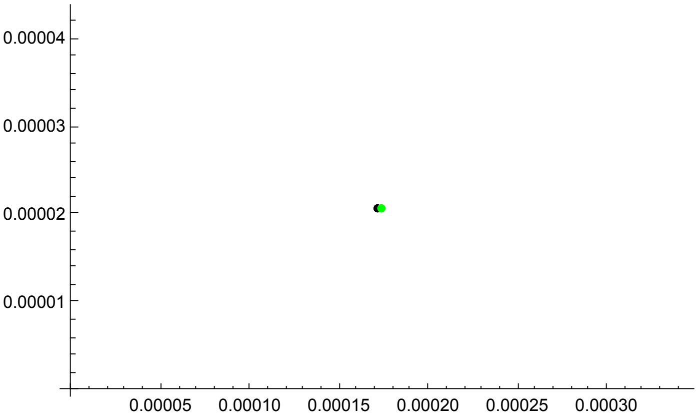


In[•]:=
```
Show[fmAccP, OciavgP, OciavgPref, OcuiCorP, OcuiP, OavgciPCor, MccAvP]
```

Out[•]=

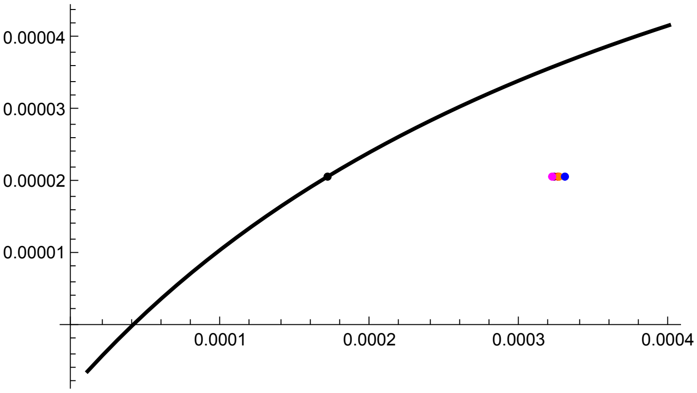


Scaled A/ci curves at areole scale: ‘acik’ is areole avg ci and A from solution so should follow FM; aciUk is ciU vs sum of upper and lower fluxes (should be equal to Aksol) but will show deviation from FM to extent lower fluxes non-zero.

```
In[•]:= Acik = Transpose[{10^6 cikM, 10^6 Aksol}];
        AciUk = Transpose[{10^6 ciUk, 10^6 Anum Aktot}];
        AUciUk = Transpose[{10^6 ciUk, 10^6 Anum AUksol}];

In[•]:= AcikP = ListPlot[Acik, PlotStyle → {Red, Thick}];

In[•]:= AciUkP = ListPlot[AciUk, PlotStyle → {Blue, Thick}];

In[•]:= AUciUkP = ListPlot[AUciUk, PlotStyle → {Magenta, Thick}];

In[•]:= scfmAci = Transpose[{10^6 fmcc, 10^6 fmA}];
        scfmAciP = ListPlot[scfmAci, PlotStyle → {Black, Thick}, Joined → True];
        (* True Farquhar model A/ci relation at areole scale *)

In[•]:= scOciavgPref = ListPlot[{{10^6 OavgciRef, 10^6 AkGT}},
           PlotStyle → Red, PlotMarkers → "OpenMarkers"]; (* find avg ci
         from PM and walking down from ciu using a giasc from ref state  *)

In[•]:= scOcuiP = ListPlot[{{10^6 Ocui, 10^6 AkGT}},
           PlotStyle → Blue, PlotMarkers → "OpenMarkers"]; (* gas x cui *)
```

*In[•]:=*

```
Show[scfmAciP, AUciUkP, AciUkP, AcikP, scOcuiP,
 scOciavgPref, PlotRange → All, AxesOrigin → {0, 0},
 AxesStyle → Directive[Black, 28], ImageSize → 600, AspectRatio → 1]
```

*Out[•]=*

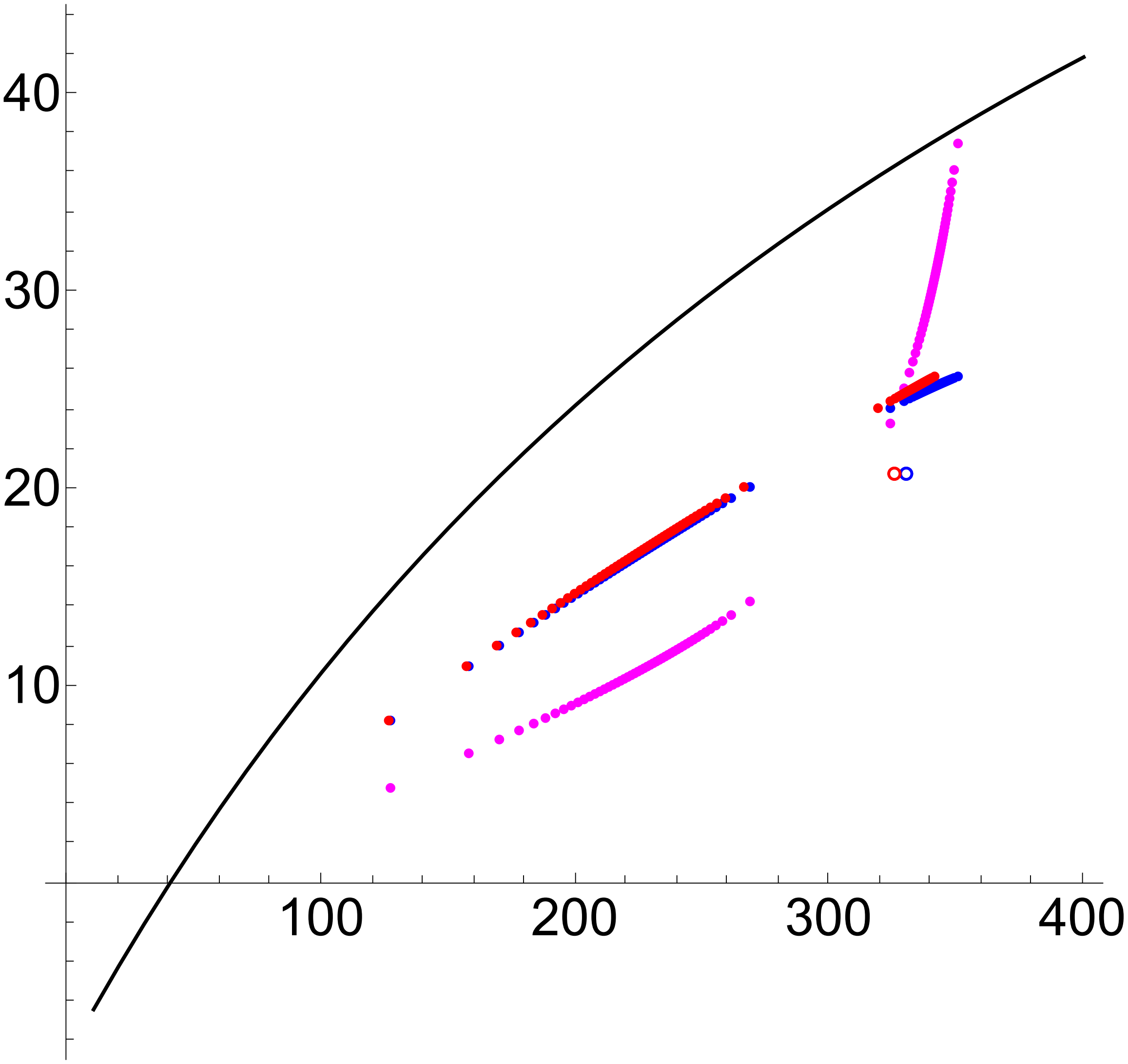


#### Build A Oci_avg curve from all solutions

*In[•]:=*

```
sol〚1〛;
```

*In[•]:=*

```
AllOcui = Table[0, Length[calist]];
AllOavgci = Table[0, Length[calist]];
AllAkGT = Table[0, Length[calist]];
```

In[•]:=

```
Do[ca = calist〚j〛;
 Aksol = Ak /. sol〚j〛 /. cu → calist〚j〛;
 fcsol = fc /. sol〚j〛 /. cu → calist〚j〛;
 ciUk = fcsol /. z → 0 /. cu → calist〚j〛;
 ciLk = fcsol /. z → L /. cu → calist〚j〛;
 clow = cl /. sol〚j〛 /. cu → calist〚j〛;
 AkGT = Total[Aksol] / Anum;
 Ocui = cu - 1.6 AkGT / gsu (* Ohmic upper ci*) /. cu → calist〚j〛;
 Oavgci = Ocui - AkGT / (3 Ogiasc);
 AllOcui〚j〛 = Ocui;
 AllOavgci〚j〛 = Oavgci;
 AllAkGT〚j〛 = AkGT;
 OAciu = Transpose[{AllOcui, AllAkGT}];
 OAciavg = Transpose[{AllOavgci, AllAkGT}], {j, 1, Length[calist]}]
```

In[•]:=

```
OAciavgP = ListPlot[OAciavg, PlotStyle → Red, Joined → True];
(* State 1 ref curve avg ci PM model and gasx cui *)
OAciuP = ListPlot[OAciu, PlotStyle → Blue, Joined → True];
(* State 1 ref curve gasx cui *)
```

#### Black line is Farquhar model and areole scale true relation, Red is gas ex A/ci based on Ohmic ci_avg using Ogiasc, Blue is Ohmic A/ciu.

In[•]:=

```
Show[OAciuP, fmAccP, OAciavgP, PlotRange → All]
```

Out[•]=

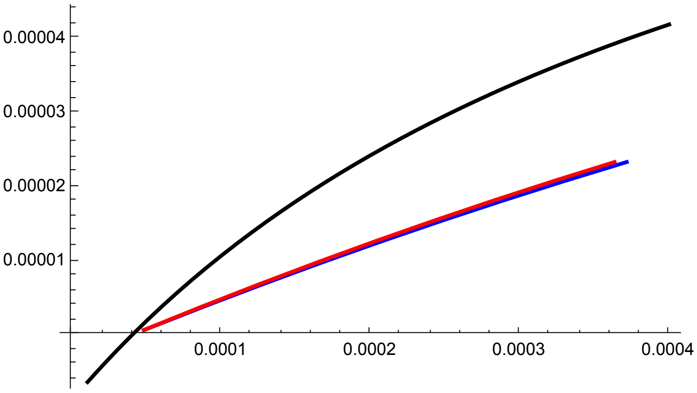


In[•]:=

```
Egs = gsu;
```

#### Accumulate Plots: avgciAciP and ciAciP are state 1 ref curves

```
In[•]:= ToExpression["OAciavgP" <> ToString[Evaluate[State]] <> " = OAciavgP "];
(* Aci curve from state of choice RED *)
ToExpression["OAciuP" <> ToString[Evaluate[State]] <> " = OAciuP "];
(* Aciu curve from state of choice BLUE *)
ToExpression["fmAccP" <> ToString[Evaluate[State]] <> " = fmAccP "];
(* Aci curve Farquhar model for kth areole ci, BLACK *)
ToExpression["OciavgPref" <> ToString[Evaluate[State]] <> " = OciavgPref "];
(* Point data: A vs Ohmic(gas ex) avg ci calculated by Parkhurst
   model from Ocui and assuming giascref from state 1, RED *)
ToExpression["OciavgP" <> ToString[Evaluate[State]] <> " = OciavgP "];
(*Point data: A vs  Ohmic (gas ex) avg ci calculated
   by Parkhurst model all current state measurements, PURPLE *)
ToExpression["OavgciPCor" <> ToString[Evaluate[State]] <> " = OavgciPCor "];
(* Point data: A vs Ohmic(gas ex) avg ci calculated by Parkhurst
   model from OcuiCor and  giascref from state 1, MAGENTA *)
ToExpression["OcuiCorP" <> ToString[Evaluate[State]] <> " = OcuiCorP "]; (* Point
 data: A vs Ohmic (gas ex) upper  ci from giasc walking up from clow, Orange *)
ToExpression["OcuiP" <> ToString[Evaluate[State]] <> " = OcuiP "];
(*Point data: A vs  Ohmic (gas ex) upper  ci, BLUE *)
ToExpression["McckMP" <> ToString[Evaluate[State]] <> " = McckMP "];
(*Point data: A vs true mean areole avg ci, GREEN *)
ToExpression["MccAvP" <> ToString[Evaluate[State]] <> " = MccAvP "];
(*Point data: A vs FM Av inverse ci, BLACK *)
ToExpression["p" <> ToString[Evaluate[State]] <> " = p "];
(* Upper pdf distribution gs *)
ToExpression["pd" <> ToString[Evaluate[State]] <> " = pd "];
(* Lower pdf distribution gs *)
ToExpression["pu" <> ToString[Evaluate[State]] <> " = pu "];
(* Upper areole distribution gs *)
ToExpression["pl" <> ToString[Evaluate[State]] <> " = pl "];
(* Lower areole distribution gs *)
ToExpression["pT" <> ToString[Evaluate[State]] <> " = pT "];
(* Total areole distribution added in parallel gs
 for water loss CO2 gain  and not for inert gas transit *)
```

##### Accumulate Data

In[•]:=
```
ToExpression["gmd" <> ToString[Evaluate[State]] <> " = gmd "];
ToExpression["γtd" <> ToString[Evaluate[State]] <> " = γtd "];
ToExpression["Ogias" <> ToString[Evaluate[State]] <> " = Ogias "];
ToExpression["Ogiasc" <> ToString[Evaluate[State]] <> " = Ogiasc "];
ToExpression["OgiascErr" <> ToString[Evaluate[State]] <> " = OgiascErr "];
ToExpression["Odci" <> ToString[Evaluate[State]] <> " = Odci "];
ToExpression["gst" <> ToString[Evaluate[State]] <> " = gst "];
ToExpression["AkGT" <> ToString[Evaluate[State]] <> " = AkGT "];
ToExpression["Egs" <> ToString[Evaluate[State]] <> " = Egs "];
ToExpression["LFA" <> ToString[Evaluate[State]] <> " = LFA "];
ToExpression["LFAErr" <> ToString[Evaluate[State]] <> " = LFAErr "];
ToExpression["ciAvgRefErr" <> ToString[Evaluate[State]] <> " = ciAvgRefErr "];
ToExpression["ciAvgCorErr" <> ToString[Evaluate[State]] <> " = ciAvgCorErr "];
ToExpression["ciUErr" <> ToString[Evaluate[State]] <> " = ciUErr "];
ToExpression["ciLErr" <> ToString[Evaluate[State]] <> " = ciLErr "];
ToExpression["ciUCorErr" <> ToString[Evaluate[State]] <> " = ciUCorErr "];
ToExpression["gsuErr" <> ToString[Evaluate[State]] <> " = gsuErr "];
ToExpression["gsuCorErr" <> ToString[Evaluate[State]] <> " = gsuCorErr "];
ToExpression["NRMSEU" <> ToString[Evaluate[State]] <> " = NRMSEU "];
ToExpression["NRMSEL" <> ToString[Evaluate[State]] <> " = NRMSEL "];
ToExpression["RMSEU" <> ToString[Evaluate[State]] <> " = RMSEU "];
ToExpression["RMSEL" <> ToString[Evaluate[State]] <> " = RMSEL "];
ToExpression["NOdci" <> ToString[Evaluate[State]] <> " = NOdci "];
ToExpression["OgmErr" <> ToString[Evaluate[State]] <> " = OgmErr "];
ToExpression["OgmRefErr" <> ToString[Evaluate[State]] <> " = OgmRefErr "];
ToExpression["OgmCorErr" <> ToString[Evaluate[State]] <> " = OgmCorErr"];
ToExpression["MgmkErr" <> ToString[Evaluate[State]] <> " = MgmkErr "];
ToExpression["MgiasckErr" <> ToString[Evaluate[State]] <> " = MgiasckErr"];
```

### Results

In[•]:=
```
gmt = {gmd1, gmd2, gmd3, gmd4, gmd5, gmd6} (* ohmic gias as ob in gasx =
  true total from inert gas exp - true avg upper and lower gs added in series *)
```

Out[•]=
```
{2.37903, 2.33352, 2.21633, 2.05679, 1.81902, 1.52708}
```

In[•]:=
```
Ogiast = {Ogias1, Ogias2, Ogias3, Ogias4, Ogias5, Ogias6}
 (* Ohmic estimates of gias from est ciu, cil assuming saturation *)
```

Out[•]=
```
{2.37903, 2.33352, 2.21633, 2.05679, 1.81902, 1.52708}
```

*In[•]:=*
```
Ogiasct = {Ogiasc1, Ogiasc2, Ogiasc3, Ogiasc4, Ogiasc5, Ogiasc6}
 (* Ohmic estimates of gias from est ciu, cil assuming saturation *)
```

*Out[•]=*
```
{1.48689, 1.45845, 1.3852, 1.28549, 1.13689, 0.954425}
```

*In[•]:=*
```
ɣtt = {ɣtd1, ɣtd2, ɣtd3, ɣtd4, ɣtd5, ɣtd6}
 (* total g for inert gas across leaf water units *)
```

*Out[•]=*
```
{0.266409, 0.256012, 0.245092, 0.232931, 0.21979, 0.205567}
```

*In[•]:=*
```
gstt = {gst1, gst2, gst3, gst4, gst5, gst6} (* total g for surfaces
  added in series as for calculating gmd from ɣtd seen by inert gas *)
```

*Out[•]=*
```
{0.300004, 0.287561, 0.275566, 0.26268, 0.249997, 0.237544}
```

*In[•]:=*
```
Odcit = {Odci1, Odci2, Odci3, Odci4, Odci5, Odci6}
 (* Ohmic ci from gas exchange with saturation and cil=cl *)
```

*Out[•]=*

$\{8.2842 \times 10^{-6}, 8.3619 \times 10^{-6}, 8.65474 \times 10^{-6}, 9.14575 \times 10^{-6}, 9.99676 \times 10^{-6}, 0.0000108768\}$

*In[•]:=*
```
AkGTt = {AkGT1, AkGT2, AkGT3, AkGT4, AkGT5, AkGT6}
 (* Total of all areole k photosynthesis from FM(mean ci of kth areole)*)
```

*Out[•]=*
```
{0.000027552, 0.0000272883, 0.0000268391, 0.000026337, 0.000025484, 0.0000233063}
```

*In[•]:=*
```
Egst = {Egs1, Egs2, Egs3, Egs4, Egs5, Egs6}
 (* gsu for E in upper cuvette, used to predict ciu from A, cu *)
```

*Out[•]=*
```
{0.600007, 0.575121, 0.551131, 0.52536, 0.499994, 0.475089}
```

*In[•]:=*
```
LFAt = {LFA1, LFA2, LFA3, LFA4, LFA5, LFA6}
 (* Total magnitude of lower leaf fluxes that net to zero,
 so twice the gross in or out*)
```

*Out[•]=*
```
{1.96473, 2.26428, 2.96637, 4.02938, 5.3047, 5.72369}
```

*In[•]:=*
```
LFAErrt = {LFAErr1, LFAErr2, LFAErr3, LFAErr4, LFAErr5, LFAErr6}
 (* Total magnitude of lower leaf fluxes that net to zero,
 so twice the gross in or out*)
```

*Out[•]=*
```
{7.97521, 9.28336, 12.3717, 17.1364, 23.3374, 27.568}
```

*In[•]:=*

```
ciAvgRefErrt = {ciAvgRefErr1, ciAvgRefErr2,
  ciAvgRefErr3, ciAvgRefErr4, ciAvgRefErr5, ciAvgRefErr6}
  (* Percent error of average ci calculated from Ocui and ref giasc versus MciAv=
  inverse Fmodel(AkGT), normalized: (ci-true ci)/true ci *)
```

*Out[•]=*

```
{-0.684605, -1.08218, -2.36268, -3.82521, -7.14808, -18.4368}
```

*In[•]:=*

```
ciAvgCorErrt = {ciAvgCorErr1, ciAvgCorErr2,
  ciAvgCorErr3, ciAvgCorErr4, ciAvgCorErr5, ciAvgCorErr6}
  (* Percent error of average ci calculated from Ocui and ref giasc versus MciAv=
  inverse Fmodel(AkGT), normalized: (ci-true ci)/true ci *)
```

*Out[•]=*

```
{-0.684605, -1.03268, -2.17626, -3.42716, -6.36545, -17.0192}
```

*In[•]:=*

```
ciUErrt = {ciUErr1, ciUErr2, ciUErr3, ciUErr4, ciUErr5, ciUErr6}
 (* Percent error of Ohmic upper ci versus true areole avg,
 (true-apparent)/true *)
```

*Out[•]=*

```
{-0.744767, -1.12185, -2.32112, -3.72216, -6.89301, -17.3221}
```

*In[•]:=*

```
ciLErrt = {ciLErr1, ciLErr2, ciLErr3, ciLErr4, ciLErr5, ciLErr6}
 (* Percent error of Ohmic upper ci versus true areole avg,
 (true-apparent)/true *)
```

*Out[•]=*

```
{-0.626968, -0.963273, -2.05372, -3.27568, -6.13685, -16.1862}
```

*In[•]:=*

```
ciUCorErrt =
 {ciUCorErr1, ciUCorErr2, ciUCorErr3, ciUCorErr4, ciUCorErr5, ciUCorErr6}
 (* Percent error of Ohmic upper ci versus true areole average,
 (true-apparent)/true *)
```

*Out[•]=*

```
{-0.744767, -1.07315, -2.13781, -3.33088, -6.1244, -15.9377}
```

*In[•]:=*

```
gsuErrt = {gsuErr1, gsuErr2, gsuErr3, gsuErr4, gsuErr5, gsuErr6}
 (* Percent error in gsu if corrected to value expected from MciAv and AkGT,
 (true-apparent)/true.*)
```

*Out[•]=*

```
{3.70691, 5.28709, 10.0618, 14.5407, 23.0294, 42.1303}
```

*In[•]:=*

```
gsuCorErrt =
 {gsuCorErr1, gsuCorErr2, gsuCorErr3, gsuCorErr4, gsuCorErr5, gsuCorErr6}
 (* Percent error in gsu if corrected to value expected from MciAv and AkGT,
 (true-apparent)/true.*)
```

*Out[•]=*

$\{3.7007 \times 10^{-14}, 0.235193, 0.843162, 1.70046, 3.13373, 5.2766\}$

*In[•]:=*
```
NRMSEUT = {NRMSEU1, NRMSEU2, NRMSEU3, NRMSEU4, NRMSEU5, NRMSEU6}
NRMSELT = {NRMSEL1, NRMSEL2, NRMSEL3, NRMSEL4, NRMSEL5, NRMSEL6}
```

*Out[•]=*
```
{0.249599, 0.290878, 0.382079, 0.491427, 0.640078, 0.821242}
```

*Out[•]=*
```
{0.249599, 0.290878, 0.382079, 0.491427, 0.640078, 0.821242}
```

*In[•]:=*
```
RMSEUT = {RMSEU1, RMSEU2, RMSEU3, RMSEU4, RMSEU5, RMSEU6}
RMSELT = {RMSEL1, RMSEL2, RMSEL3, RMSEL4, RMSEL5, RMSEL6}
```

*Out[•]=*
```
{0.149761, 0.16729, 0.210576, 0.258176, 0.320035, 0.390163}
```

*Out[•]=*
```
{0.149761, 0.16729, 0.210576, 0.258176, 0.320035, 0.390163}
```

*In[•]:=*
```
NOdcit = {NOdci1, NOdci2, NOdci3, NOdci4, NOdci5, NOdci6}
```

*Out[•]=*
```
{1.0561, 1.0767, 1.13363, 1.22156, 1.38124, 1.6453}
```

*In[•]:=*
```
OgmErrt = {OgmErr1, OgmErr2, OgmErr3, OgmErr4, OgmErr5, OgmErr6}
```

*Out[•]=*
```
{1.78257, 2.70513, 5.59657, 8.6117, 14.9156, 31.6459}
```

*In[•]:=*
```
OgmRefErrt =
 {OgmRefErr1, OgmRefErr2, OgmRefErr3, OgmRefErr4, OgmRefErr5, OgmRefErr6}
```

*Out[•]=*
```
{1.78257, 2.78784, 5.889, 9.19464, 15.9033, 32.7949}
```

*In[•]:=*
```
OgmCorErrt =
 {OgmCorErr1, OgmCorErr2, OgmCorErr3, OgmCorErr4, OgmCorErr5, OgmCorErr6}
```

*Out[•]=*
```
{1.78257, 2.66373, 5.44968, 8.31742, 14.413, 31.0565}
```

*In[•]:=*
```
OgiascErrt =
 {OgiascErr1, OgiascErr2, OgiascErr3, OgiascErr4, OgiascErr5, OgiascErr6}
```

*Out[•]=*
```
{5.3123, 7.12373, 11.7881, 18.1377, 27.6011, 39.2207}
```

*In[•]:=*
```
MgmkErrt = {MgmkErr1, MgmkErr2, MgmkErr3, MgmkErr4, MgmkErr5, MgmkErr6}
```

*Out[•]=*

$\{-6.93889 \times 10^{-16}, 0., -6.93889 \times 10^{-16},$
$-8.32667 \times 10^{-16}, -5.55112 \times 10^{-16}, -9.71445 \times 10^{-16}\}$

*In[•]:=*
```
MgiasckErrt =
 {MgiasckErr1, MgiasckErr2, MgiasckErr3, MgiasckErr4, MgiasckErr5, MgiasckErr6}
```

*Out[•]=*

$\{1.15949 \times 10^{-14}, 6.08027 \times 10^{-15}, -1.41402 \times 10^{-14},$
$3.39364 \times 10^{-15}, 6.08027 \times 10^{-15}, -1.41402 \times 10^{-16}\}$

#### Data plots

In[•]:=
```
pɣ = ListPlot[Transpose[{NRMSEUT, 1 / ɣtt}], PlotStyle → Black, PlotRange → All];
(* Total true R for whole leaf inert gas *)
```

In[•]:=
```
pgs = ListPlot[Transpose[{NRMSEUT, 1 / gstt}], PlotStyle → Blue, PlotRange → All];
(* Ohmic Rs upper and lower added in series *)
```

In[•]:=
```
pgm = ListPlot[Transpose[{NRMSEUT, 1 / gmt}], PlotStyle → Green];
(* Diff of total minus sum of surfaces gives ohmic est of Rgias *)
```

In[•]:=
```
pOgias =
  ListPlot[Transpose[{NRMSEUT, Ogiast / gias}], PlotStyle → Red, Joined → True];
(* gias is ɣm true water ias conductance *)
```

#### Distributions

In[•]:=
```
Show[p1, p2, p3, p4, p5, p6, pd6, pd2, pd3, pd4, pd5, pd1, PlotRange → All,
 AxesStyle → Directive[Black, 28], PlotStyle → {Thick}, AspectRatio → 1]
```

Out[•]=

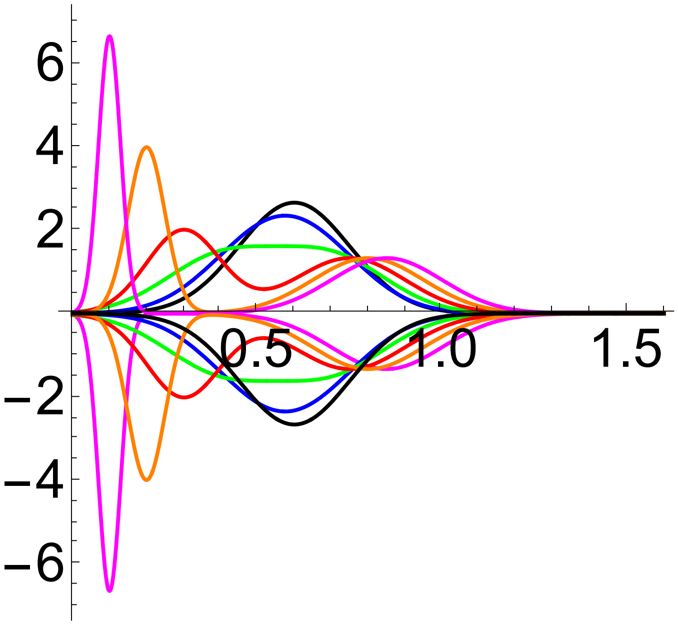

*In[●]:=*

```
Show[pu1, pu2, pu3, pu4, pu5, pu6, AxesStyle → Directive[Black, 18], PlotRange → All]
Show[pl6, pl2, pl3, pl4, pl5, pl1, AxesStyle → Directive[Black, 18], PlotRange → All]
Show[pT1, pT2, pT3, pT4, pT5, pT6, AxesStyle → Directive[Black, 18],
 PlotRange → {{0, 100}, {0, 2}}, AxesOrigin → {0, 0}]
```

*Out[●]=*

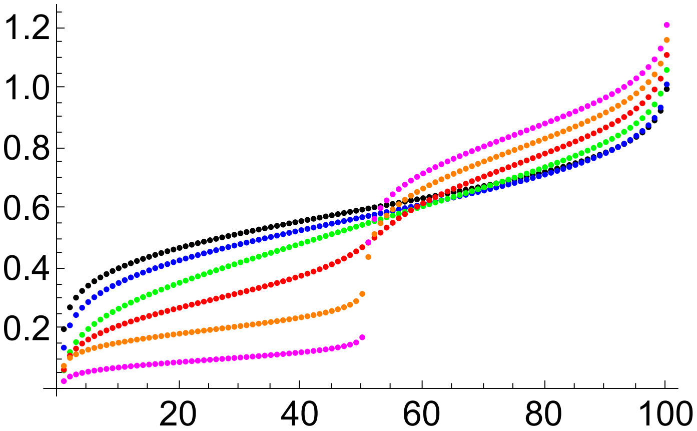


*Out[●]=*

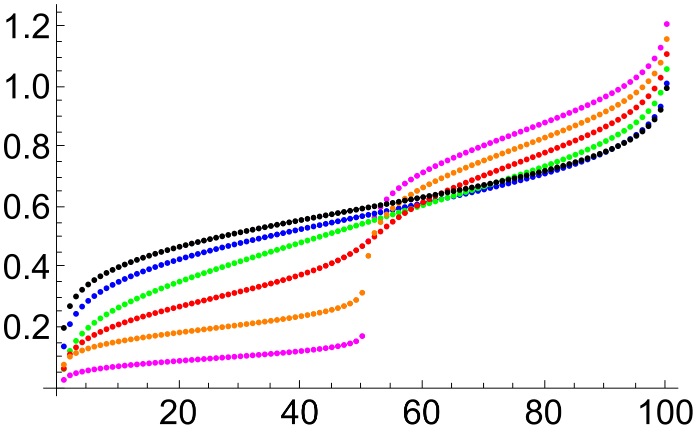


*Out[●]=*

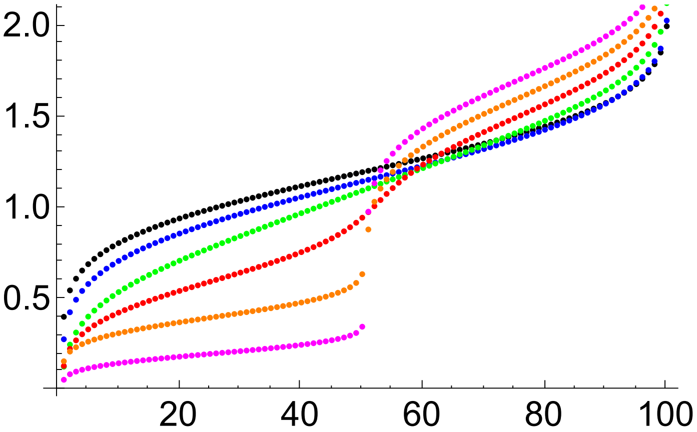

#### A/ci plots

*In[ ]:=*

```
Show[fmAccP1, OAciavgP1, OciavgPref1, OciavgPref2, OciavgPref3, OciavgPref4,
 OciavgPref5, OciavgPref6, PlotRange → {{.00032, .00035}, {.000021, .000027}},
 AxesOrigin → {.00032, .000021}, AxesStyle → Directive[Black, 28],
 PlotStyle → {Black, Thick}, ImageSize → 800, AspectRatio → 2 / 3 ]
```

*Out[ ]=*

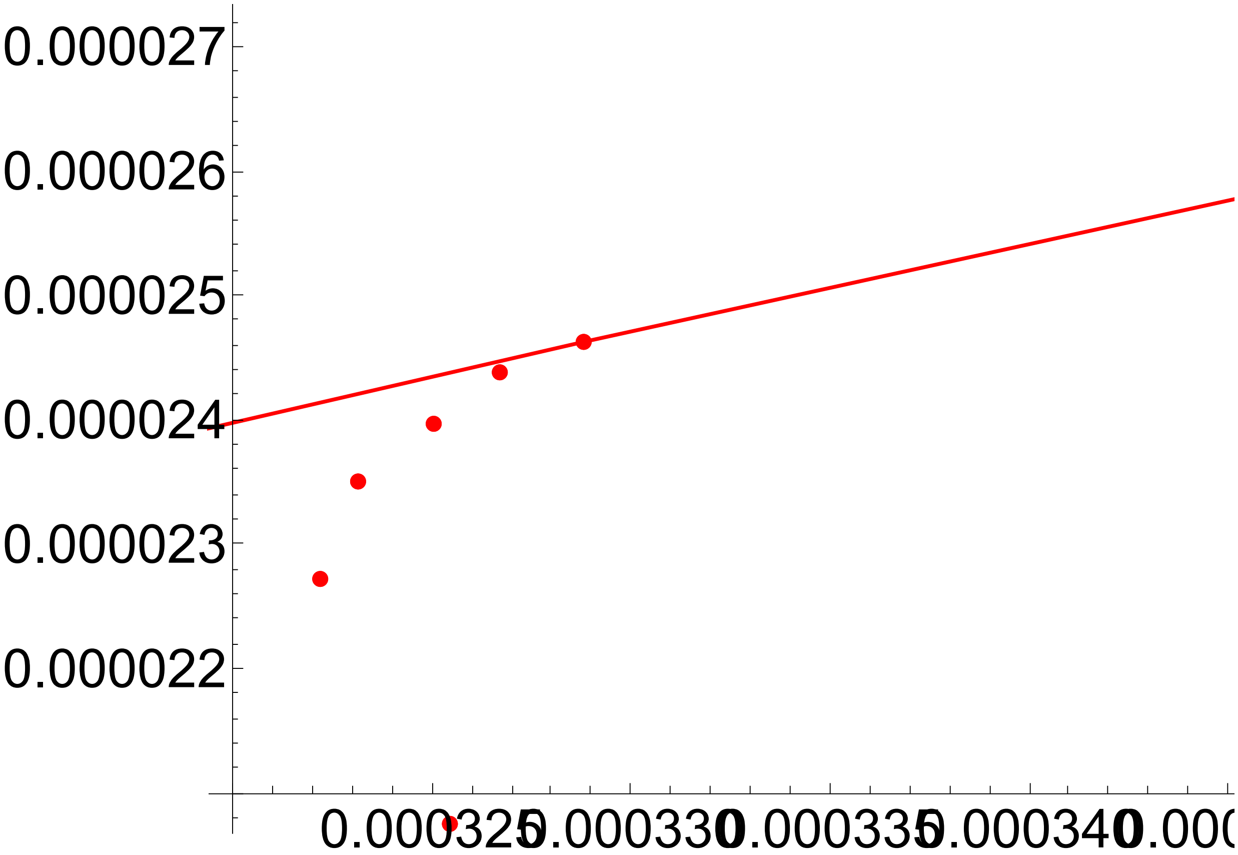

*In[•]:=*

```
Show[fmAccP1, OAciuP1, OcuiP1, OcuiP2, OcuiP3, OcuiP4, OcuiP5,
 OcuiP6, PlotRange → {{.00032, .00035}, {.00002, .0000265}},
 AxesOrigin → {.00032, .000020}, AxesStyle → Directive[Black, 28],
 PlotStyle → {Black, Thick}, ImageSize → 800, AspectRatio → 2 / 3]
```

*Out[•]=*

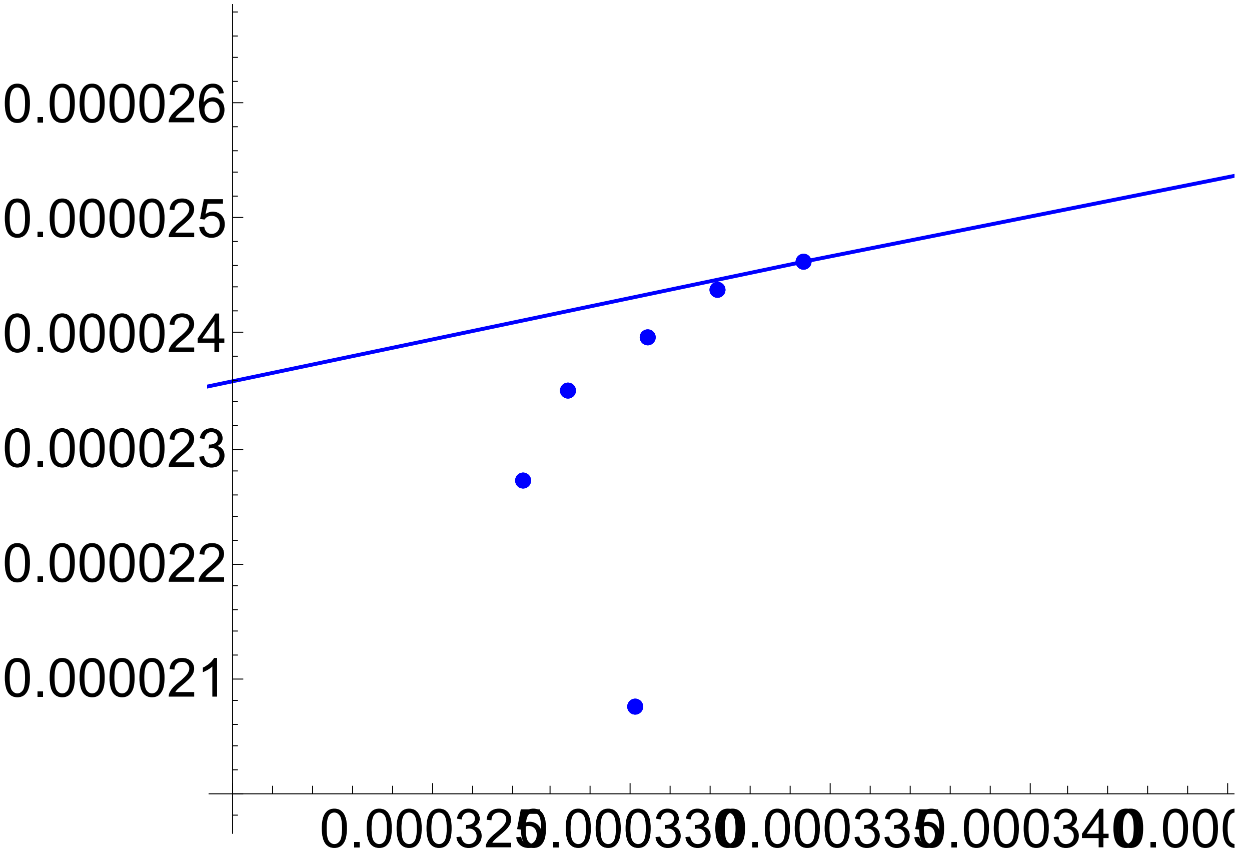

*In[•]:=*

```
Show[scfmAciP, AUciUkP, AciUkP, AcikP, scOcuiP, scOciavgPref,
 PlotRange → {{210, 350}, {0, 40}}, AxesOrigin → {210, 0},
 AxesStyle → Directive[Black, 28], ImageSize → 600, AspectRatio → 1]
```

*Out[•]=*

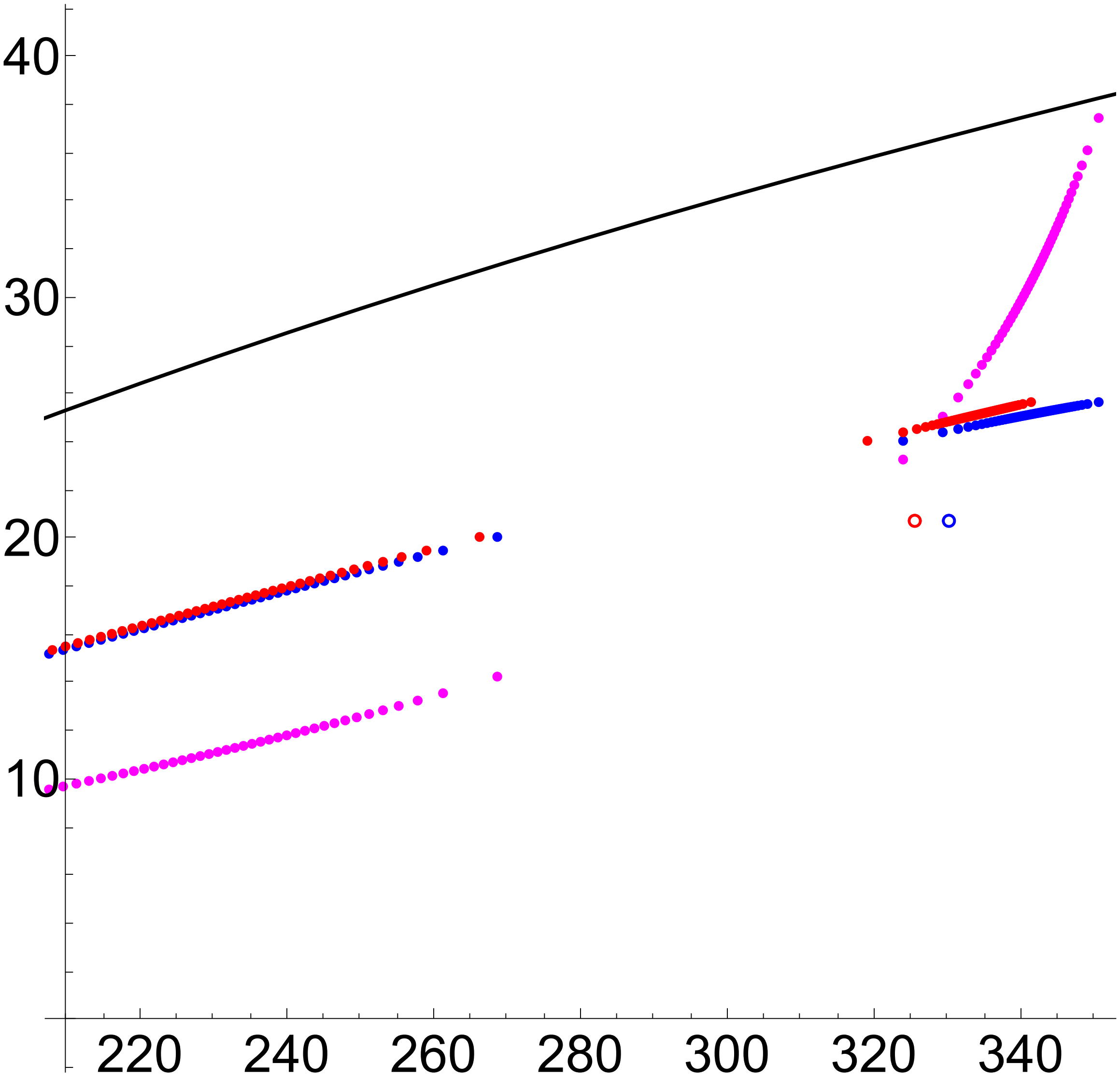


*In[•]:=*

```
(*Show[fmAciP1, McikMP1, McikMP2, McikMP3,
 McikMP4, McikMP5, McikMP6, PlotRange → All,
 AxesStyle → Directive[Black, 28], PlotStyle → {Black, Thick} ]*)
```

*In[•]:=*

```
(*Show[fmAciP1, MciAvP1, MciAvP2, MciAvP3,
 MciAvP4, MciAvP5, MciAvP6, PlotRange → All,
 AxesStyle → Directive[Black, 28], PlotStyle → {Black, Thick} ]*)
```

*In[•]:=*

```
Show[pγ, pgs, pgm, AxesOrigin → {0.125, 0},
 PlotRange → All, AxesStyle → Directive[Black, 28],
 PlotStyle → {Thick}, ImageSize → 500, AspectRatio → 1]
```

*Out[•]=*

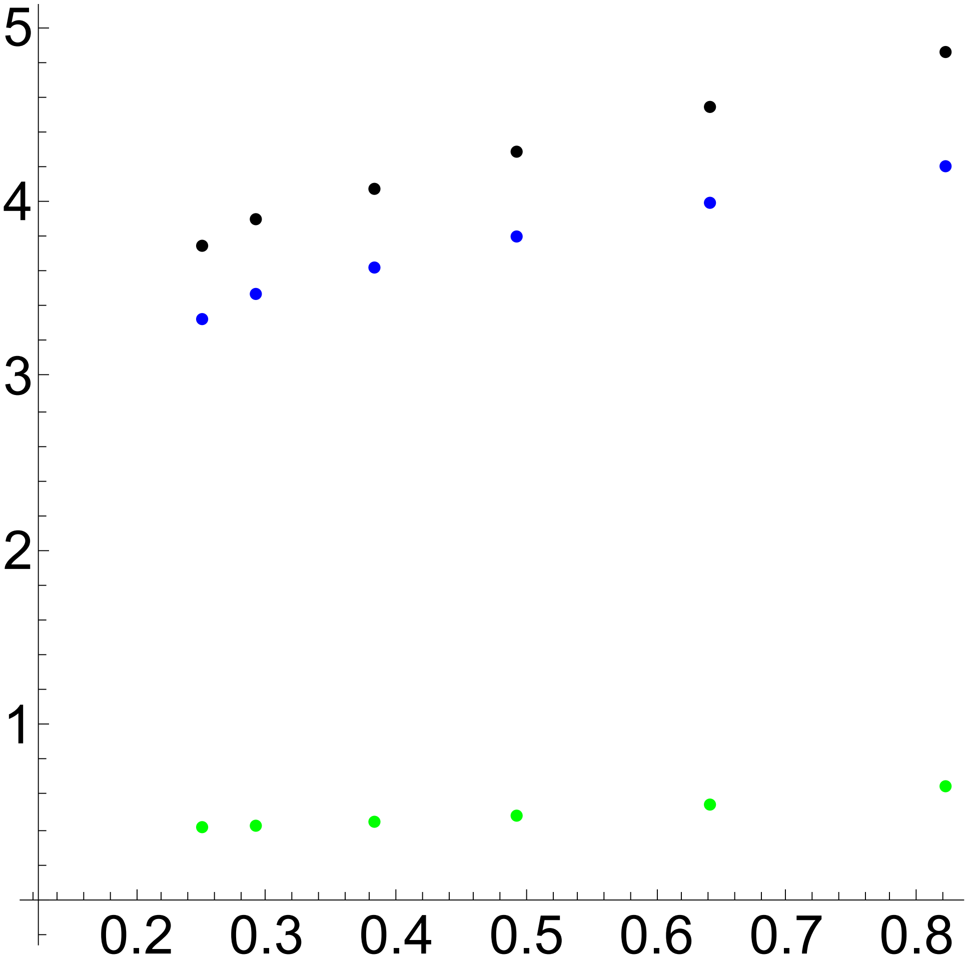

#### Check that true areole mean ci’s recover true material properties gm, giasc

In[•]:=

```
ListPlot[Transpose[{NRMSEUT, MgmkErrt}],
 AxesStyle → Directive[Black, 28], PlotRange → All, PlotStyle → {Black, Thick},
 ImageSize → 600, AspectRatio → 1, AxesOrigin → {0, 0}]
```

Out[•]=

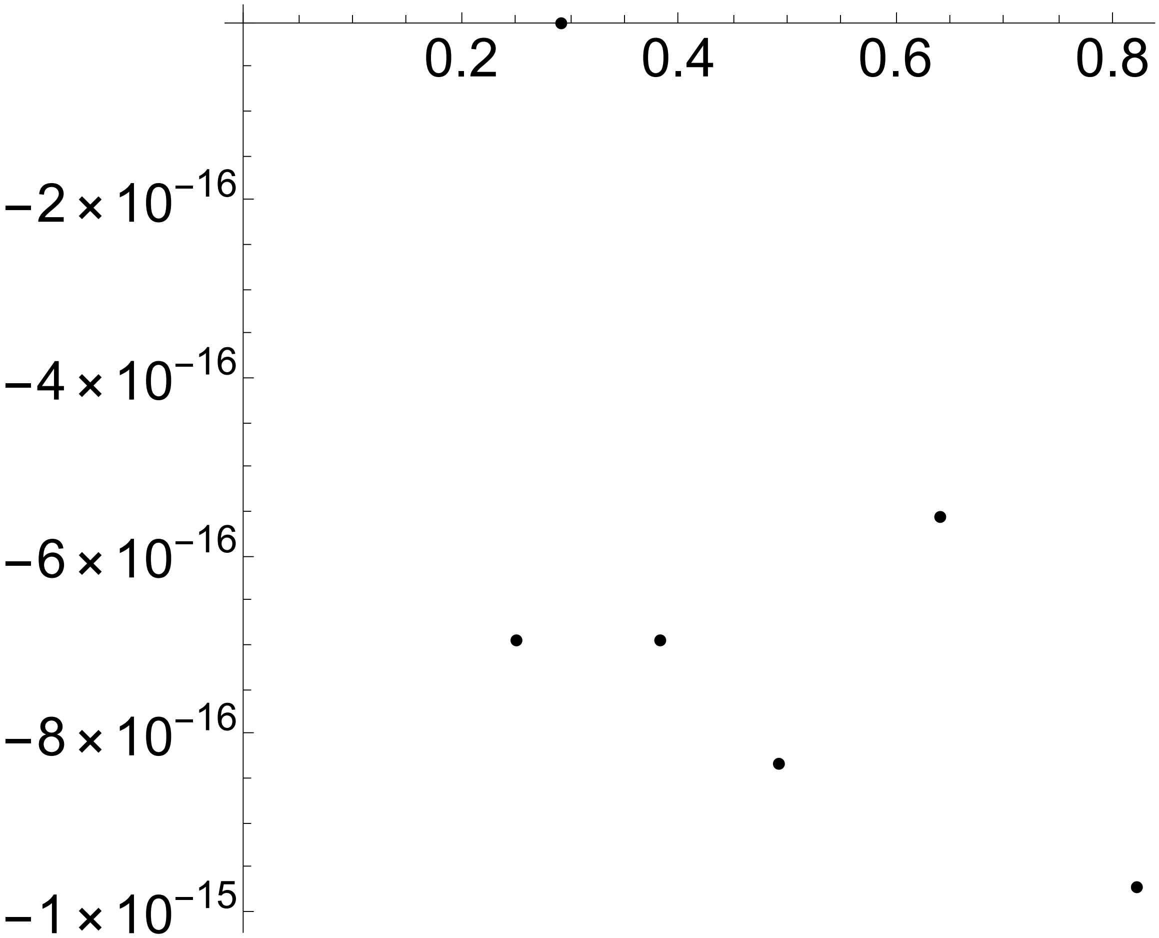

*In[•]:=*

```
ListPlot[Transpose[{NRMSEUT, MgiasckErrt}],
 AxesStyle → Directive[Black, 28], PlotRange → All, PlotStyle → {Black, Thick},
 ImageSize → 600, AspectRatio → 1, AxesOrigin → {0, 0}]
```

*Out[•]=*

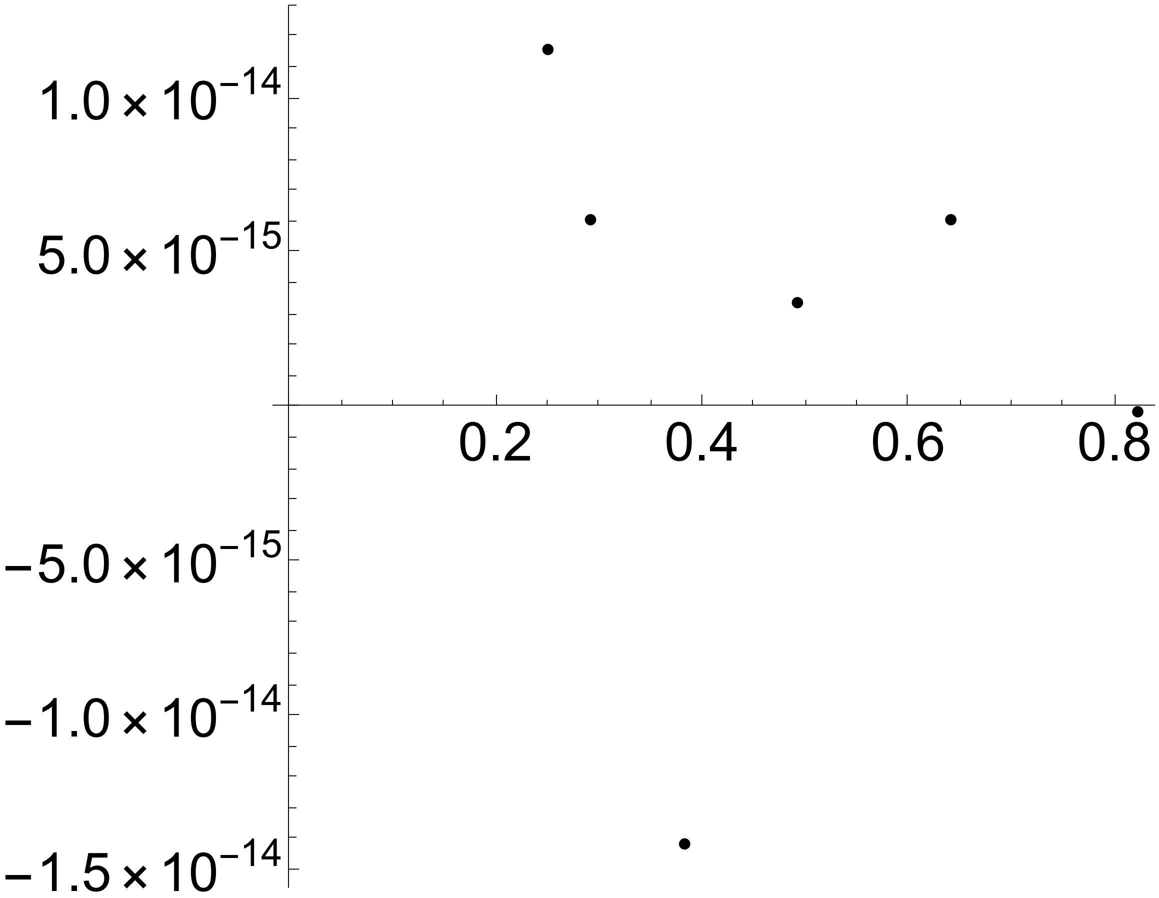

#### Errors in GX inferred ci (using ciL=clow) versus true areole means

*In[•]:=*

```
ListPlot[Transpose[{NRMSEUT, -ciUErrt}], AxesStyle → Directive[Black, 28],
 PlotRange → {{0.125, 0.9}, {0, 20}}, PlotStyle → {Black, Thick},
 ImageSize → 600, AspectRatio → 1, AxesOrigin → {0.125, 0}]
```

*Out[•]=*

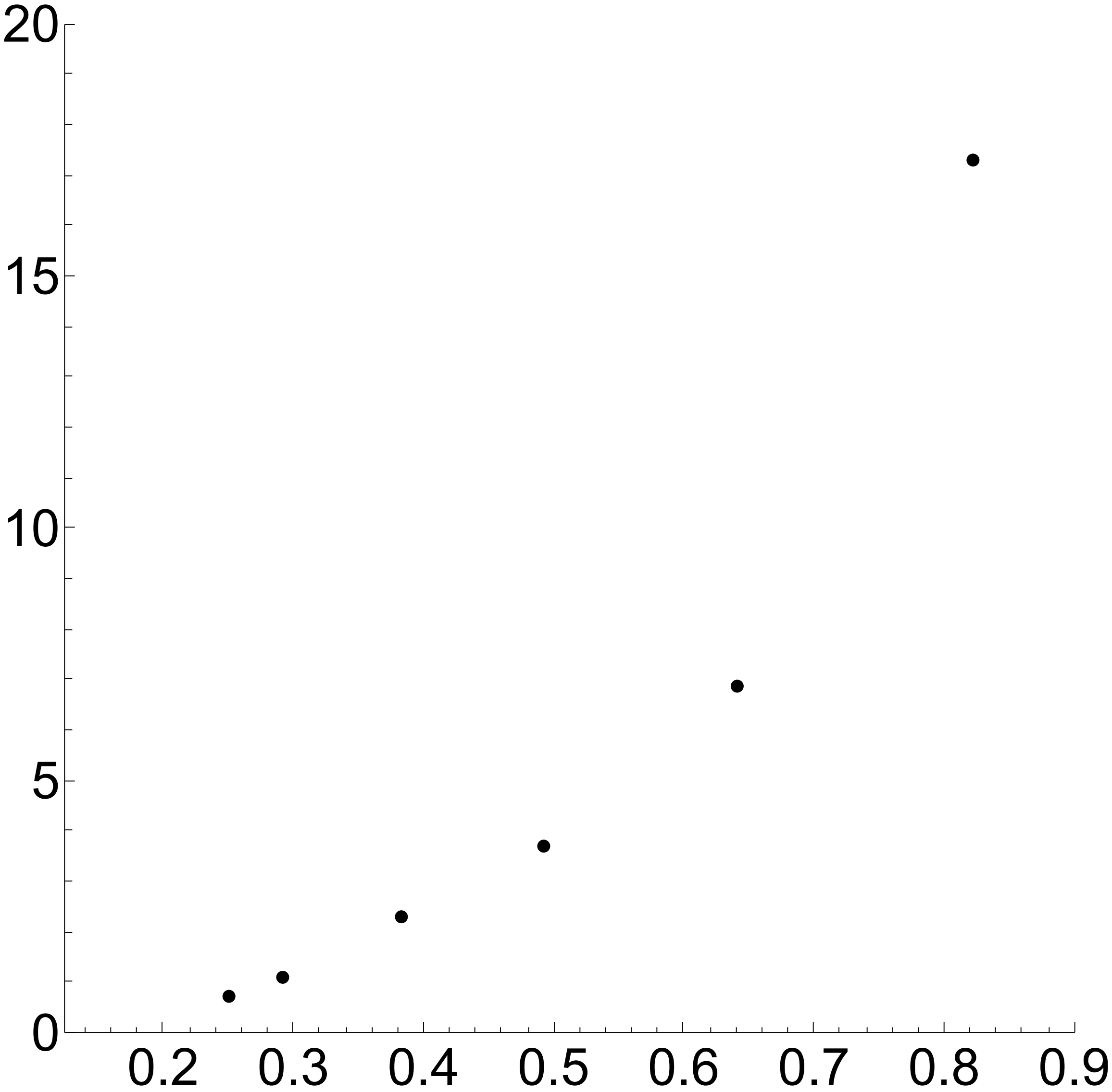

*In[•]:=*

```
ListPlot[Transpose[{NRMSEUT, -ciLErrt}], AxesStyle → Directive[Black, 28],
 PlotRange → {{0.125, 0.9}, {0, 20}}, PlotStyle → {Black, Thick},
 ImageSize → 600, AspectRatio → 1, AxesOrigin → {0.125, 0}]
```

*Out[•]=*

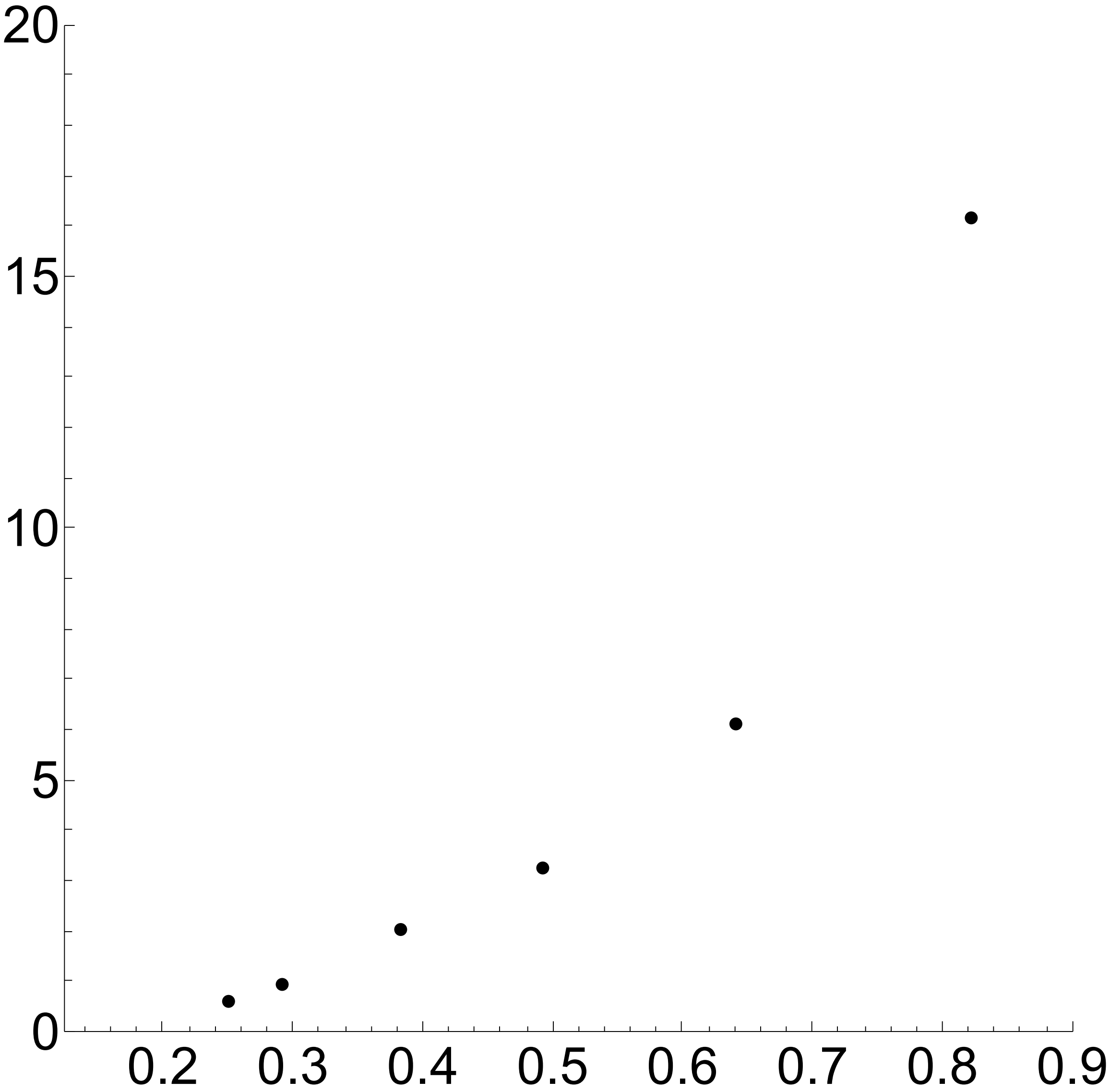

#### Turn NOdci into error as true-ob/true?

*In[•]:=*

```
ListPlot[Transpose[{NRMSEUT, NOdcit}], AxesStyle → Directive[Black, 28],
 PlotRange → {{0.125, 0.9}, {0, 2}}, PlotStyle → {Black, Thick},
 ImageSize → 600, AspectRatio → 1, AxesOrigin → {0.125, 0}]
```

*Out[•]=*

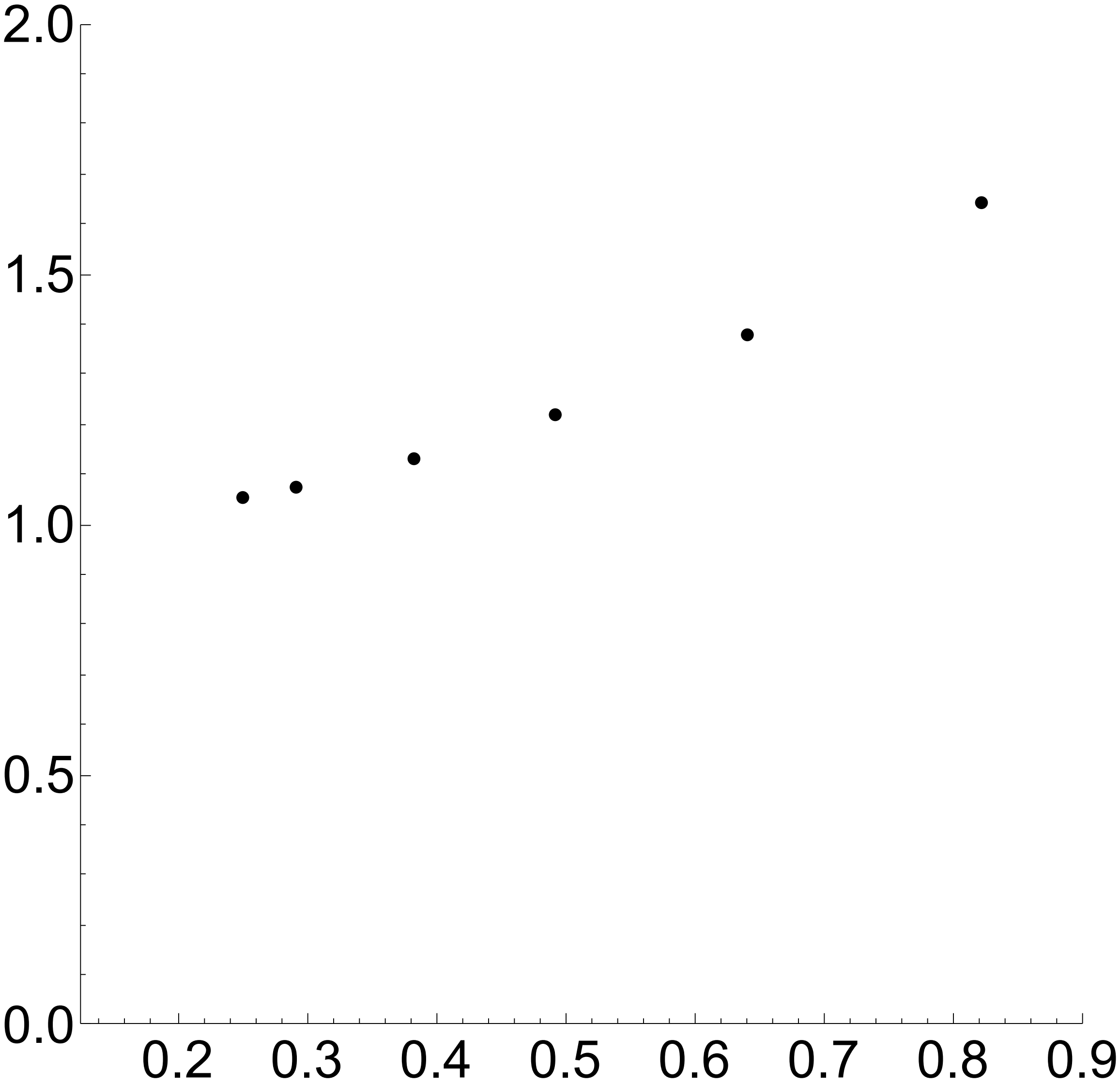

##### Absolute lower co2 flux as proportion of A total (upper surface flux as net lower zero)

*In[•]:=*

```
ListPlot[Transpose[{NRMSEUT, LFAErrt}], AxesStyle → Directive[Black, 28],
 PlotRange → {{0.125, 0.9}, {0, 50}}, PlotStyle → {Black, Thick},
 ImageSize → 600, AspectRatio → 1, AxesOrigin → {0.125, 0}]
```

*Out[•]=*

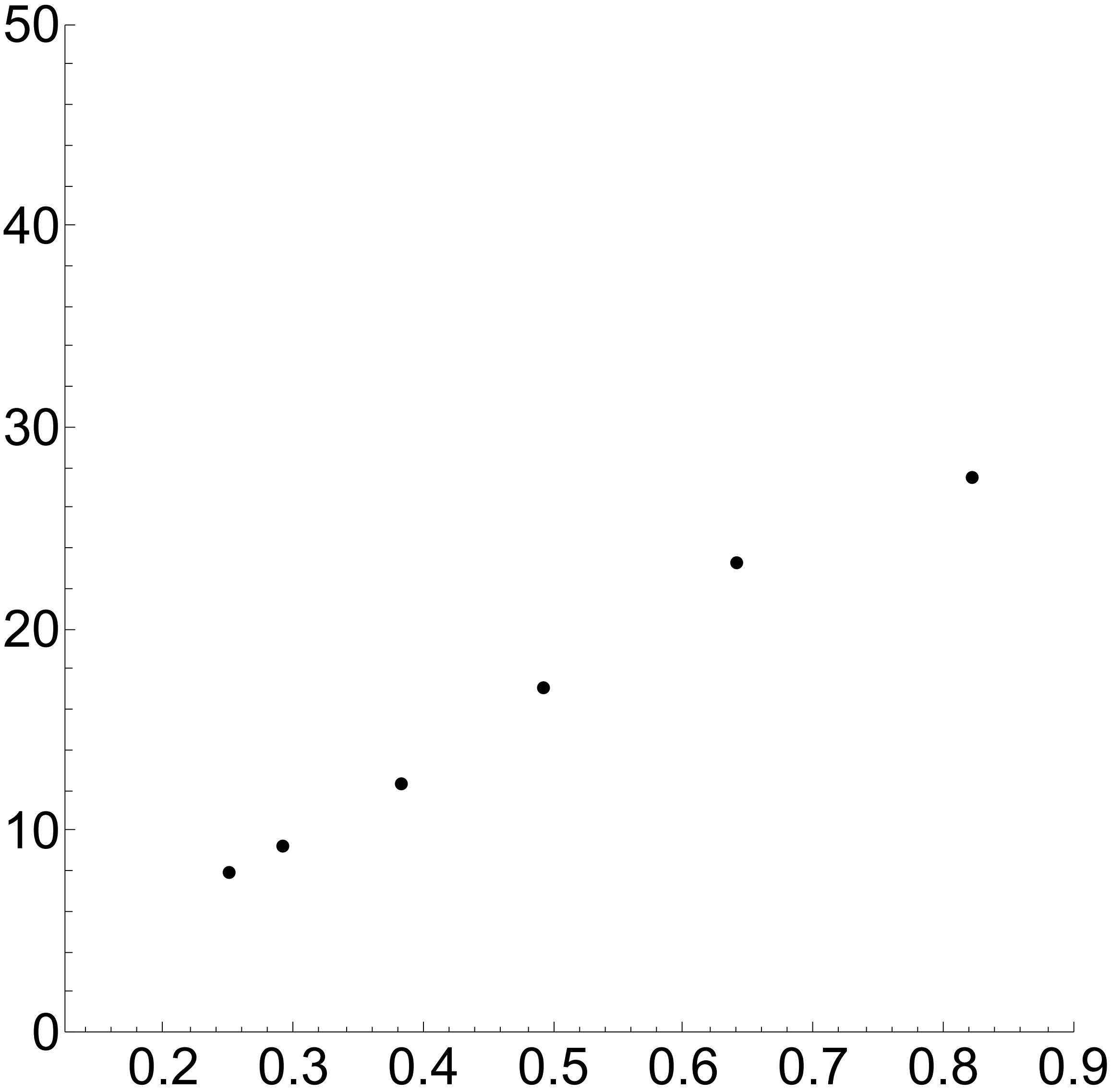

#### Errors in GX inferred conductances versus true (specified) properties

*In[•]:=*

```
ListPlot[Transpose[{NRMSEUT, -gsuErrt}], AxesStyle → Directive[Black, 28],
 PlotRange → {{0.125, 0.9}, {0, -60}}, PlotStyle → {Black, Thick},
 ImageSize → 600, AspectRatio → 1, AxesOrigin → {0.125, -60}]
```

*Out[•]=*

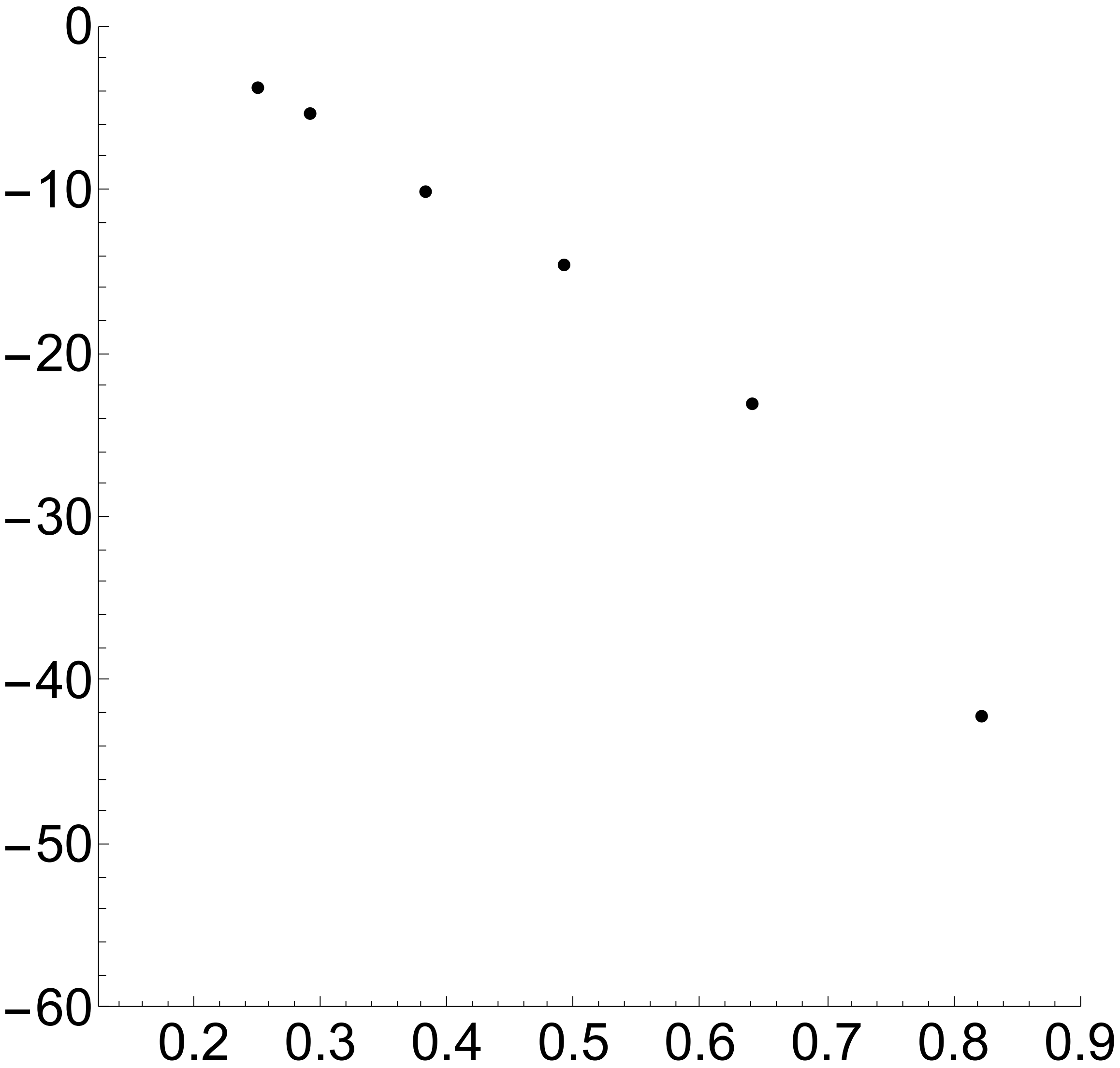

*In[•]:=*

```
ListPlot[Transpose[{NRMSEUT, -OgiascErrt}], AxesStyle → Directive[Black, 28],
 PlotRange → {{0.125, 0.9}, {0, -60}}, PlotStyle → {Black, Thick},
 ImageSize → 600, AspectRatio → 1, AxesOrigin → {0.125, -60}]
```

*Out[•]=*

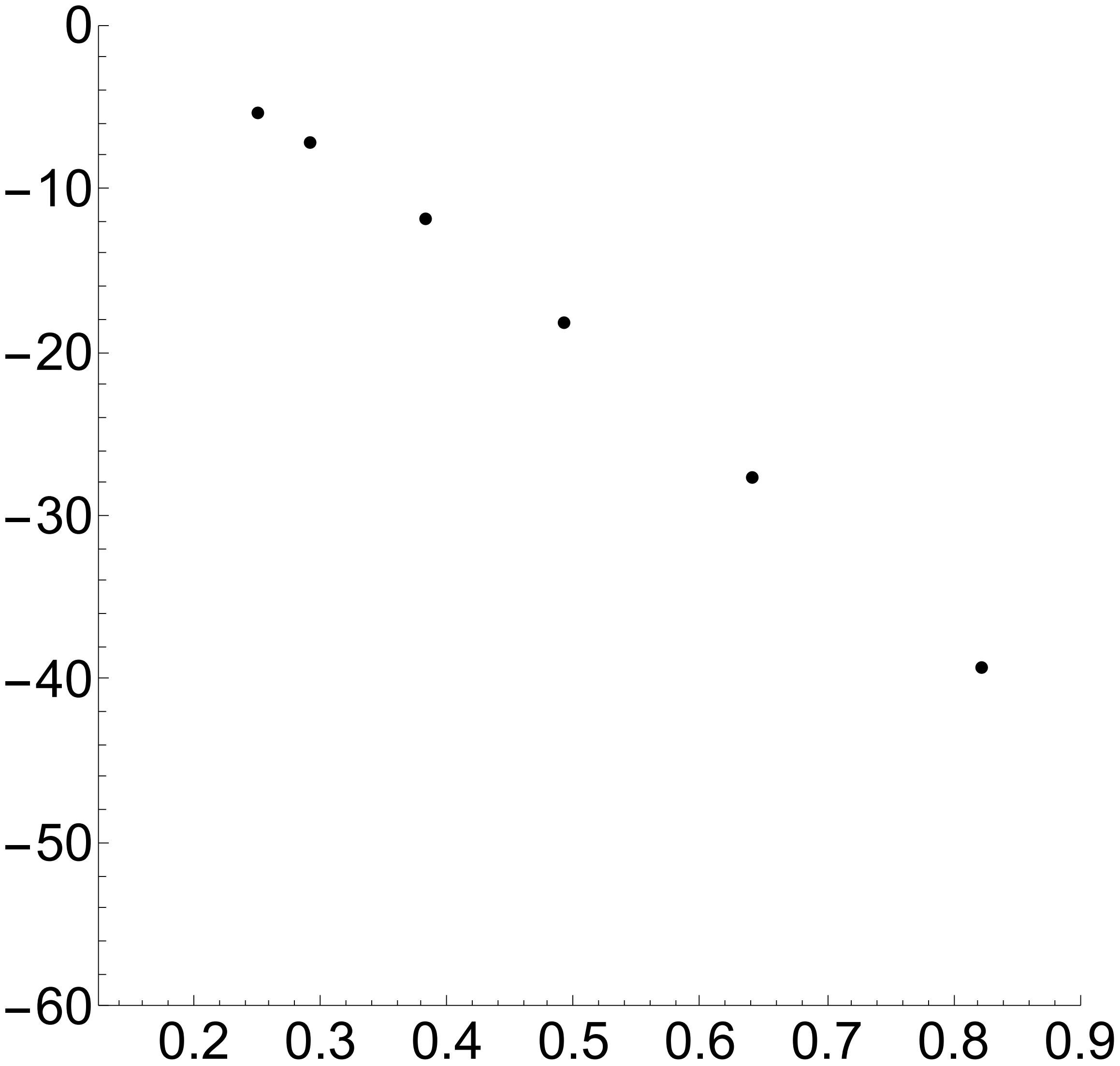

*In[•]:=*

```
ListPlot[Transpose[{NRMSEUT, -OgmErrt}], AxesStyle → Directive[Black, 28],
 PlotRange → {{0.125, 0.9}, {0, -40}}, PlotStyle → {Black, Thick},
 ImageSize → 600, AspectRatio → 1, AxesOrigin → {0.125, -40}]
```

*Out[•]=*

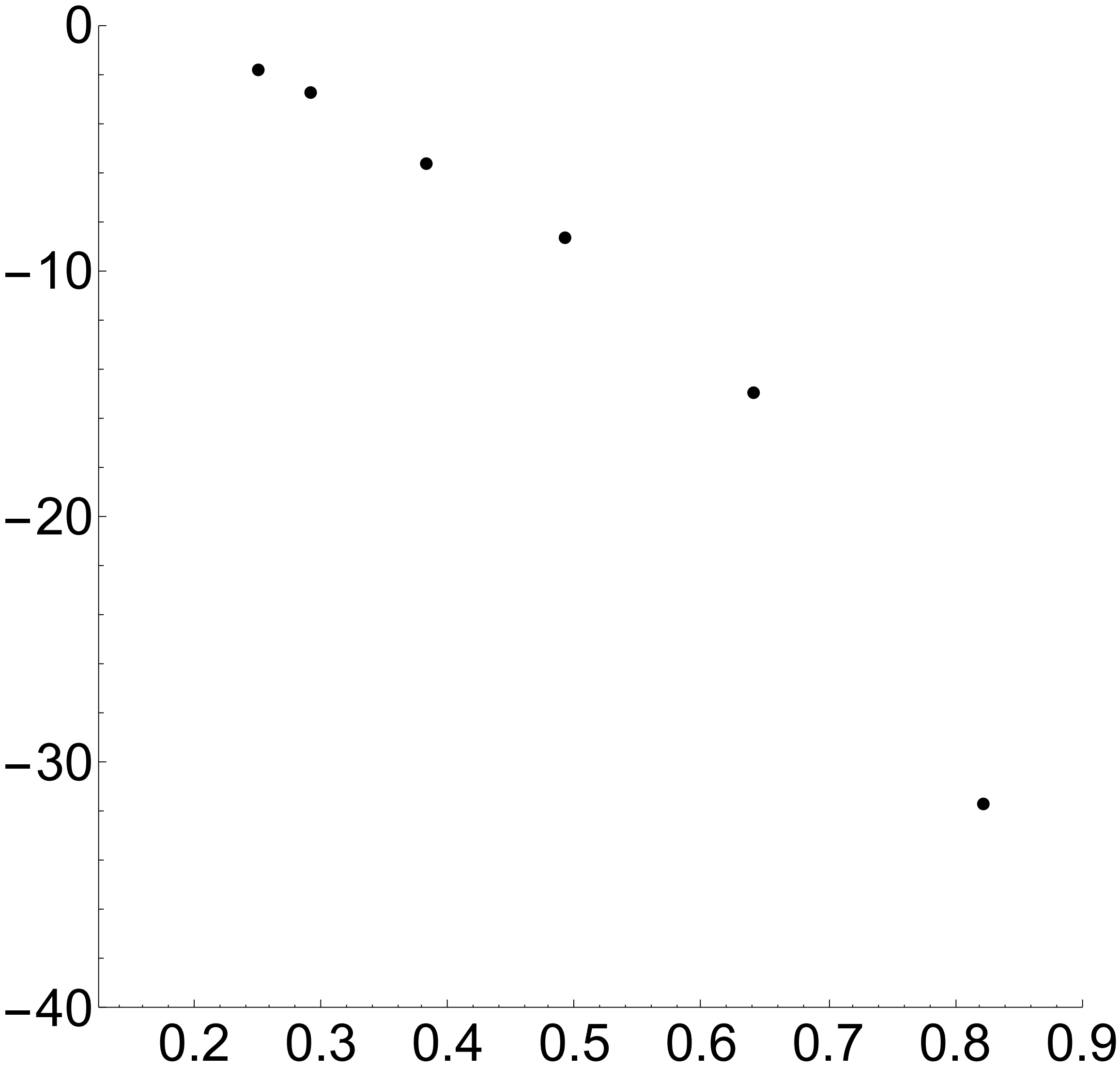
