## Supplementary material for "Ghosts in the machine: Shifting distributions of temperature and stomatal aperture manifest as artifactual behavior in leaf gas exchange variables": Notes S5

```
In[•]:= Remove["Global`*"]
```

### Specify distributions and alignment for all simulations

```
In[•]:= Dsu1 = 0.5 (PDF[NormalDistribution[.6, 0.15], x]) +
            0.5 (PDF[NormalDistribution[.6, 0.15], x]);
        Dsl1 = 0.5 (PDF[NormalDistribution[.6, 0.15], x]) +
            0.5 (PDF[NormalDistribution[.6, 0.15], x]);

In[•]:= Dsu2 = 0.5 (PDF[NormalDistribution[0.5, 0.15], x]) +
            0.5 (PDF[NormalDistribution[.7, 0.15], x]);
        Dsl2 = 0.5 (PDF[NormalDistribution[0.5, 0.15], x]) +
            0.5 (PDF[NormalDistribution[.7, 0.15], x]);

In[•]:= Dsu3 = 0.5 (PDF[NormalDistribution[.4 , 0.15], x]) +
            0.5 (PDF[NormalDistribution[.8, 0.15], x]);
        Dsl3 = 0.5 (PDF[NormalDistribution[.4 , 0.15], x]) +
            0.5 (PDF[NormalDistribution[.8, 0.15], x]);

In[•]:= Dsu4 = 0.5 (PDF[NormalDistribution[0.3, 0.1], x]) +
            0.5 (PDF[NormalDistribution[.9, 0.15], x]);
        Dsl4 = 0.5 (PDF[NormalDistribution[0.3, 0.1], x]) +
            0.5 (PDF[NormalDistribution[.9, 0.15], x]);

In[•]:= Dsu5 = 0.5 (PDF[NormalDistribution[0.2, 0.05], x]) +
            0.5 (PDF[NormalDistribution[1, 0.2], x]);
        Dsl5 = 0.5 (PDF[NormalDistribution[0.2, 0.05], x]) +
            0.5 (PDF[NormalDistribution[1, 0.2], x]);

In[•]:= Dsu6 = 0.5 (PDF[NormalDistribution[0.1, 0.03], x]) +
            0.5 (PDF[NormalDistribution[1.1, 0.2], x]);
        Dsl6 = 0.5 (PDF[NormalDistribution[0.1, 0.03], x]) +
            0.5 (PDF[NormalDistribution[1.1, 0.2], x]);

In[•]:= alignlist = {1, 1, 1, 1, 1, 1};

In[•]:= xrange = 1.6;
```

### Areole ci model: Dimensional parameters non-varying. Set giascref from state 1 that is carried

### across all states.

#### Energy Balance parameters to vary

```
In[•]:= RN = 0.6 × 0.01 λ; (* nominal for gsu=600 mmol and dX 0.01; λE W m-2; E= 6 mmol *)

In[•]:= AF = 1; (* Increase in effective area for sensible transport due to lateral
          diffusino o fheat on leaf surface. MakesMkes sensible more efficient
          as would in psatially explicit model wehre heat could flow laterally *)
```

#### Energy Balance constant parameters

```
In[•]:= R = 8.3145; (*gas constant Joules per mole per Kelvin*)

In[•]:= Patm = 1.013 × 10^5 ;(*atm pressure in Pa*)

In[•]:= Ta = 273.15 + 28.31(* air temp *)

Out[•]=
        301.46

In[•]:= λ = 44 000;(* *)
```

In[•]:= $$\chi[rh\_, \theta\_] := rh \left(1.28 \; \frac{R \, 298.15}{Patm} \; Exp\left[-\frac{44\,000}{R} \left(\frac{1}{\theta} - \frac{1}{298.15}\right)\right]\right)$$

```
In[•]:= χa = χ[.75, Ta];

In[•]:= kvh = AF .026;(* heat cond air J m-2 s-1 K-1*)

In[•]:= cD = 40.2 * 2.5 × 10^-5 ;
        (* molar vol  air times diff water vapor scaled to co2, molar conductivity *)

In[•]:= δ = cD / 2; (* mol m-2 s-1 , 1.5 to 3 for high fan speed LI 6800 *)
```

#### areole parameters ci model

```
In[•]:= Anum = 100; (* Number of distinct areoles for discretization *)

In[•]:= L = 200 × 10^-6; (*  m leaf thickness cotton *)

In[•]:= τ = 1; (* tortuosity, path/length squared, max plausible? *)
        ϕ = 0.5 ; (* air fraction *)

In[•]:= cD = 40.2 * 2.5 × 10^-5 ;
        (* molar vol  air times diff water vapor scaled to co2, molar conductivity *)

In[•]:= (*cu= 400 *10^-6;  mol co2 /  mol air,
        actually is mole fraction not concentration  *)
        (*cl= 400 *10^-6;*)
```

```
In[•]:= Atot = 18 × 10^-6 ;(*umol m-2 s-1*)

In[•]:= Amin = 4 × 10^-6;

In[•]:= Amax = 36 × 10^-6;
```

In[•]:= $\text{gias} = 1 \Big/ \dfrac{\tau\, L}{\phi\ \text{cD}}$; (* mol/m2/s, all water conductances have this unit *)

```
In[•]:= γm = gias

Out[•]=
        2.5125

In[•]:= giasc = gias / 1.6; (* convert to co2 *)

In[•]:= giascRef;(* From State 1 Ogiasc reference state *)

In[•]:= gm = .2; (* 0.1 mol m-2 s-1*)
```

#### Farquhar model parameters and functions: these assume a leaf area basis

```
In[•]:= vcm = 100 × 10^-6 ;(* 125 base mol m-2 s-2 Vc max *)

In[•]:= Kc = 318 × 10^-6 ; (* 318 base Michaelis constant for co2, mol mol-1 *)

In[•]:= Ko = 0.471; (* Michaelis constant for o2, mol mol-1 *)

In[•]:= O2 = 0.21 ;(* mole fraction O2 *)

In[•]:= J = 300 × 10^-6; (* mol e- m-2 s-1*)

In[•]:= Rd = 0; (* dark respiration rate*)

In[•]:= calist = {50, 100, 150, 200, 250, 300, 350, 400, 450} 10^-6;
        (* mol fraction of co2: restricted to Range where Av applies *)

In[•]:= Γ = 40 × 10^-6; (* co2 compensation mole fraction without dark Rd*)
```

In[•]:= $\text{Av} = \dfrac{\text{vcm}\,(\text{cc} - \Gamma)}{\text{Abs}[\text{cc}] + \text{Kc}\left(1 + \frac{\text{O2}}{\text{Ko}}\right)} - \text{Rd}$; (*c limited *)

In[•]:= $\text{Aj} = \dfrac{J\,(\text{cc} - \Gamma)}{4\,(\text{Abs}[\text{cc}] + 2\,\Gamma)} - \text{Rd}$; (*c saturated EJ limited *)

Out[•]=

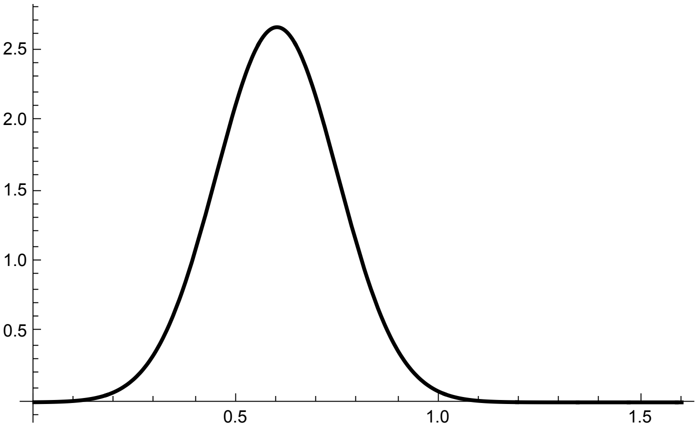


##### What is the mean values of this distribution of conductances?

In[•]:= $\text{gsu} = \text{Re}\left[\int_0^{\infty} \gamma\text{un}\, x \, dx\right]$

Out[•]=

```
0.60002
```

#### Total Conductance two sides plus $\gamma$m (inert gas experiment): find apparent gias from inert gas experiment

##### Try to discretize gs; first find the bounding gs values from low to high that describe equal fractions of leaf area

```
In[•]:= Clear[y]
```

```
In[•]:= gint = Table[0, Anum];
```

```
In[•]:= areole = Table[0, Anum];
```

In[•]:= $\text{Do}\Big[\text{sol} = \text{NSolve}\left[\int_0^{y} \gamma\text{un}\, dx == i / \text{Anum}, y, \text{Reals}\right];$

```
  areole〚i〛 = i / Anum - (i - 1) / Anum;
  y = y /. sol;
  gint〚i〛 = y〚1〛;
  Clear[y], {i, 1, Anum - 1}]
```

In[•]:= $\text{SolL} = \text{NSolve}\left[\int_0^{y} \gamma\text{un}\, dx == .99999, y, \text{Reals}\right]$

Out[•]=

```
{{y → 1.23973}}
```

*In[•]:=* **yL = y /. SolL**

*Out[•]=*

{1.23973}

*In[•]:=* **gint〚Anum〛 = yL〚1〛**

*Out[•]=*

1.23973

##### Find the average value of gs for each of these intervals

*In[•]:=* **gdisc = Table[0, Length[gint]];**

*In[•]:=* $\text{gdisc}[\![1]\!] = \text{Re}\left[\int_0^{\text{gint}[\![1]\!]} \gamma\text{un}\, x \, dx\right]$

*Out[•]=*

0.00201119

*In[•]:=* $\text{Do}\left[\text{gdisc}[\![i]\!] = \text{Re}\left[\int_{\text{gint}[\![i-1]\!]}^{\text{gint}[\![i]\!]} \gamma\text{un}\, x \, dx\right], \{i, 2, \text{Anum}\}\right]$

##### gdisc are the average conductances for each equal area patch of areole (1/L): sum them up to find the global average (equal weights add to 1)

*In[•]:=* $\sum_{i=1}^{\text{Anum}} \text{gdisc}[\![i]\!]$

*Out[•]=*

0.600007

#### Lower surface

##### Find normalization condition: Laisk eq 4 such that y axis is proportion of all stomata/leaf area characterized by that conductance value given by the x axis

*In[•]:=* $\text{norm} = \text{Re}\left[\int_0^{\infty} \gamma\text{l} \, dx\right]$

*Out[•]=*

0.999968

*In[•]:=* $\gamma\text{ln} = \gamma\text{l} / \text{norm}$

*Out[•]=*

$2.6597\, e^{-22.2222\,(-0.6+x)^2}$

*In[•]:=* $\text{Re}\left[\int_0^{\infty} \gamma\text{ln} \, dx\right]$

*Out[•]=*

1.

*In[•]:=*

```
pd = Plot[-γln, {x, 0, xrange}, PlotStyle → {clist〚State〛, Thick}, PlotRange → All]
```

*Out[•]=*

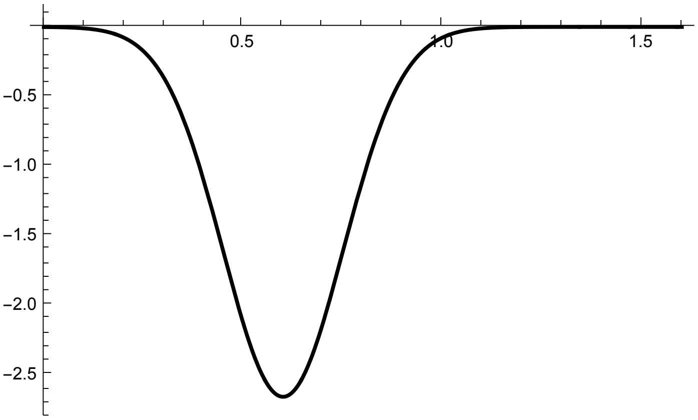


#### What is the mean values of this distribution of conductances?

*In[•]:=*

$$\text{gsl} = \text{Re}\left[\int_0^{\infty} \gamma\text{ln}\, x \, dx\right]$$

*Out[•]=*

```
0.60002
```

#### Try to discretize gs; first find the bounding gs values from low to high that describe equal fractions of leaf area

*Out[•]=*

$7.83505 \times 10^{-21}$

*Out[•]=*

```
1.96473
```

*In[•]:=*

```
LFAErr = 100 LFA / (Total[(AUksol + ALksol)] 10^6)
```

*Out[•]=*

```
7.97521
```

#### Energy balance at areole scale: simple balance of dominant terms: absorbed

radiation, sensible and latent heat: RN=H+λE. As the areole heats up, driving force increases but so does H, leading to inhomogenous Ek.

This is for amphi leaf with same external mole fraction of water vapor on both sides, so just add upper and lower surface areole conductances in parallel and double BL conductance.

```
In[•]:= ETk = Table[0, Anum];

In[•]:= ETUk = Table[0, Anum];
        ETLk = Table[0, Anum];

In[•]:= dXk = Table[0, Anum];
        VPDk = Table[0, Anum];
        Tk = Table[0, Anum];
        RNk = Table[RN, Anum]; (* solving energy balance on leaf area basis *)

In[•]:= H = Table[0, Anum];

In[•]:= Do[Tk〚i〛 = Tl /. FindRoot[RNk〚i〛 ==
              λ ((((1 / (Anum gdisc〚i〛) + δ / cD)^-1) + (1 / (Anum gdiscl〚i〛) + δ / cD)^-1))
                (χ[1, Tl] - χa) + 2 kvh / δ (Tl - Ta),
             {Tl, Ta}, MaxIterations → 200], {i, 1, Anum}]

In[•]:= Do[dXk〚i〛 = (χ[1, Tk〚i〛] - χa), {i, 1, Anum}];

In[•]:= Do[ETk〚i〛 =
          dXk〚i〛 ((((1 / (Anum gdisc〚i〛) + δ / cD)^-1) + (1 / (Anum gdiscl〚i〛) + δ / cD)^-1)), {i,
          1, Anum}]

In[•]:= Do[ETUk〚i〛 = dXk〚i〛 ((1 / (Anum gdisc〚i〛) + δ / cD)^-1), {i, 1, Anum}]

In[•]:= Do[ETLk〚i〛 = dXk〚i〛 ((1 / (Anum gdiscl〚i〛) + δ / cD)^-1), {i, 1, Anum}]

In[•]:= Do[H〚i〛 = 2 kvh / δ (Tk〚i〛 - Ta), {i, 1, Anum}]

In[•]:= Do[VPDk〚i〛 = dXk〚i〛 Patm 10^-3, {i, 1, Anum}]
```

In[•]:= $dXM = (1 / Anum) \sum_{i=1}^{Anum} dXk[[i]]$

Out[•]=

0.00824038

In[•]:= $VPDM = (1 / Anum) \sum_{i=1}^{Anum} VPDk[[i]]$

Out[•]=

0.834751

#### Find effective upper surface GX gs from upper mean E and mean driving force dX; compare to gsu

*In[●]:=*

$$\mathbf{ETM = (1 / Anum) \sum_{i=1}^{Anum} ETUk[\![i]\!]}$$

*Out[●]=*

0.00369099

*In[●]:=*

$$\mathbf{gsET = \left(\frac{dXM}{ETM} - \frac{\delta}{cD}\right) \wedge -1}$$

*Out[●]=*

0.577178

*In[●]:=* **gsu - gsET**

*Out[●]=*

0.0228293

#### Find effective lower surface GX gs from upper mean E and mean driving force dX; compare to gsl

*In[●]:=*

$$\mathbf{ETLM = (1 / Anum) \sum_{i=1}^{Anum} ETLk[\![i]\!]}$$

*Out[●]=*

0.00369099

*In[●]:=*

$$\mathbf{gslET = \left(\frac{dXM}{ETLM} - \frac{\delta}{cD}\right) \wedge -1}$$

*Out[●]=*

0.577178

*In[●]:=* **gsl - gslET**

*Out[●]=*

0.0228293

##### EB plots of VPD and Temperature across areoles

```
In[•]:= pvpd = ListPlot[VPDk,  PlotStyle → clist⟦State⟧]
```

Out[•]=

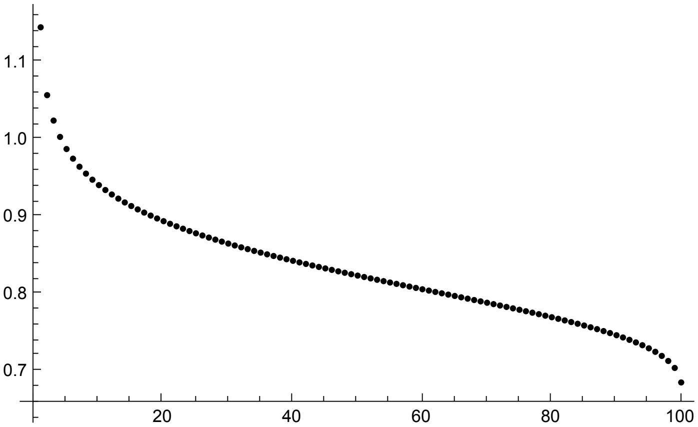


```
In[•]:= pTk = ListPlot[Tk - 273.15, PlotStyle → clist⟦State⟧]
```

Out[•]=

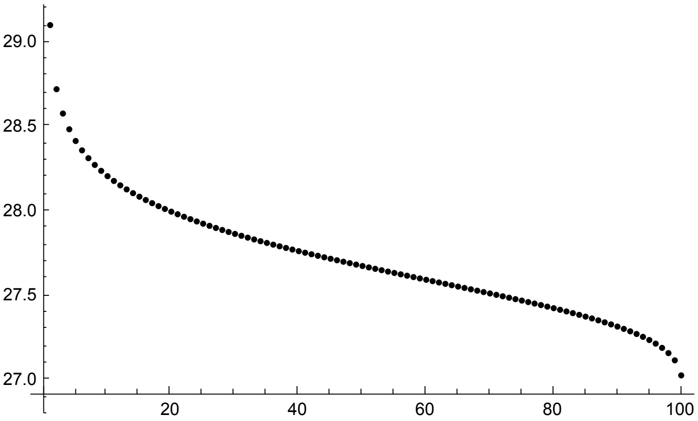


---

#### Find Ohmic Equivalent terms as observed by gas exchange, or as corrected by giascref from prior experiment (O_Ref) or giascRef and walked up from CiL==CL (O_Cor).

#### Note that nice to show that 1D average Ohmic framework holds for calculations that involve avg c co2

concentrations, homogenous conductances (giasc, gm) even if A non-homogenous?

That is, if ciu=cu-A/gsu is broken and ciu not equal to mean areole ciu Mciuk, does Mciavg=Mciuk-AkGT/3 giasc? Or, does InvFM(MAk)=Mcck=Mciuk-MAk(1/(3 giasc)+1/gm)? In Words: Does inverse model of mean A give a cc equal to the mean cc across all areoles, and is this equal to the mean ciu across all areoles expected from the drop in Co2 from mean A and true gias,c and gm?

```
In[•]:= AkGT = Total[Aktot];
        (* Gas ex measures total CO2 flux into leaf: for some experiments lower
           is net zero aso thia represents total CO2 into upper surface *)
```

##### Ohmic model ci,u based on observed upper surface GX inferences (AkGT, gsET)

```
In[•]:= Ocui = cu - 1.6 AkGT / gsET /. cu → calist〚8〛
Out[•]=
        0.000331708
```

##### Ohmic ci,l based on zero lower net flux

```
In[•]:= Ocli = clow ; (* Ohmic lower ci*)
```

##### Delta ci from Ohmic models

```
In[•]:= Odci = Ocui - Ocli; (*Ohmic delta ci through leaf*)
```

##### Find Ohmic gias in water units from Parkhurst model of ci with uptake from one surface

```
In[•]:= ORiasc = 2 Odci / AkGT (* Ohmic IAS Res to co2 based on Parkhurst idea that for
            homogeneous uptake through thickness avg co2 mol travels half distance *)
Out[•]=
        0.461595
```

```
In[•]:= Ogiasc = 1 / ORiasc (* compare to giasc *)
Out[•]=
        2.1664

In[•]:= ORias = ORiasc / 1.6 (* Ohmic IAS Res to H2O*)
Out[•]=
        0.288497

In[•]:= Ogias = 1 / ORias (* Ohmic gias for water, compare to gias *)
Out[•]=
        3.46624

In[•]:= Oavgci = Ocui - AkGT / (3 Ogiasc)
Out[•]=
        0.000327917
```

##### Ohmic average ci and cui computed using ‘true’ reference giasc

##### State 1 only: Set giascref value to current giasc

```
In[•]:= OgiascRef = If[State == 1, Ogiasc, OgiascRef] (* Set ref value for remaining sims *)
Out[•]=
        2.1664

In[•]:= OcuiCor = clow + AkGT / (2 OgiascRef)
           (* Ohmic upper ci 'corrected' for unsat with reference state Ogiasc *)
Out[•]=
        0.000331708

In[•]:= OavgciRef = Ocui - AkGT / (3 OgiascRef)
           (* Ohmic avg ci using a giascref measured in first state and assumed
             constant - but if mde this correction would also correct cui, as below *)
Out[•]=
        0.000327917

In[•]:= OavgciCor = OcuiCor - AkGT / (3 OgiascRef)
           (* Ohmic avg ci 'corrected' for unsat with reference state giasc *)
Out[•]=
        0.000327917
```

#### Areole (true) ci measures and aggregates (mean across areoles ))

```
In[•]:= ciukM = Total[ciUk] / Anum;

In[•]:= cilkM = Total[ciLk] / Anum;

In[•]:= McckM = Total[cckM] / Anum ; (* mean of cc's across areoles *)

In[•]:= McikM = Total[cikM] / Anum; (* mean of average ci's across areoles *)
```

```
In[•]:= dcikM = Total[dcik] / Anum; (* average dci across all areoles *)

In[•]:= Mgmk = AkGT / (McikM - McckM)
Out[•]=
        0.2

In[•]:= Mgiasck = AkGT / (3 (ciukM - McikM))
Out[•]=
        1.57031

In[•]:= MgmkErr = (gm - Mgmk) / gm;
        MgiasckErr = (giasc - Mgiasck) / giasc;
```

#### Inverse modeling of Ohmic avg ci, ciu, cc from true FM fed A averaged across leaf surface and true gm, giasc compared to areole mean quantities:<br>Expected to hold for all sims (Check) as products of areole specific properties with constants (gm, giasc) should be well-behaved.

```
In[•]:= MccAv = cc /. FindRoot[AkGT == Av, {cc, McckM}]
Out[•]=
        0.000203371

In[•]:= MciAv = MccAv + AkGT / gm
Out[•]=
        0.000326548

In[•]:= MciAVErr = 100 (McikM - MciAv) / McikM
Out[•]=
        0.0176218

In[•]:= MciuAv = MciAv + AkGT / (3 giasc)
Out[•]=
        0.000331777

In[•]:= MciuAvErr = 100 (ciukM - MciuAv) / ciukM
Out[•]=
        0.0173441
```

#### Ohmic gm inference based on current observed gias,c AkGT and inverted FM to get Ohmic cc (MccAv)

```
In[•]:= Ogm = AkGT / (Oavgci - MccAv) (* Allows giasc to change in reponse to info about
            dci from zero net lower flux and so absorb error: expect compensates *)
Out[•]=
        0.197801
```

#### Ohmic gm from Ocui and gias,c corrected back to ref state

*In[•]:=*

```
OgmRef = AkGT / (OavgciRef – MccAv) (* using ref state from
    first run should lead to large errors as distribution changes *)
```

*Out[•]=*

```
0.197801
```

#### Ohmic gm from cui walked up from cL and gias,c corrected back to ref state

*In[•]:=*

```
OgmCor = AkGT / (OavgciCor – MccAv)
```

*Out[•]=*

```
0.197801
```

#### Ohmic errors relative to true areole means: This comparison is valid if areole means behave well above

*In[•]:=*

```
ciAvgRefErr = 100 (MciAv – OavgciRef) / MciAv
    (* Percent error of average ci walked down from Ociu and ref giasc *)
```

*Out[•]=*

```
–0.419366
```

*In[•]:=*

```
ciAvgCorErr = 100 (MciAv – OavgciCor) / MciAv
    (* Percent error of average ci walked down from OciuCor and ref giasc *)
```

*Out[•]=*

```
–0.419366
```

*In[•]:=*

```
ciUErr =  100 (ciukM – Ocui) / ciukM
    (* Percent error of upper ci calculated gas ex vs true areole mean value *)
```

*Out[•]=*

```
0.0382731
```

*In[•]:=*

```
ciLErr = 100 (cilkM – Ocli) / cilkM
```

*Out[•]=*

```
–0.626968
```

*In[•]:=*

```
ciUCorErr =
 100 (ciukM – OcuiCor) / ciukM (* Error in ciu walked up from clow with giascref *)
```

*Out[•]=*

```
0.0382731
```

```
In[•]:= gsuErr = 100 (gsu - (1.6 AkGT / (cu - MciuAv))) / gsu /.
    cu → calist〚8〛 (* Percent error in gsu relative to value that gives correct
      Fm expected value in OHmic calculation: gsu is true average for surface,
     but as it is variable at areole level and A is too so the ratio of the
      averages misbehaves. Suppressing as not sure makes sense to show? *)
Out[•]=
        3.70691

In[•]:= gsErr = 100 (gsET - gsu) / gsu (* Error in apparent gsET vs true gsu *)
Out[•]=
        -3.80484

In[•]:= gsuCorErr =
   100 (gsu - (1.6 AkGT / (cu - OcuiCor))) / gsu /. cu → calist〚8〛 (*error in inferenece
      of gsu based on correcting from lower surface with ref giasc *)
Out[•]=
        3.80484

In[•]:= NOdci = Odci / dcikM (* cui-clow relative to true mean areole dci *)
Out[•]=
        0.724848

In[•]:= OgmErr = 100 (gm - Ogm) / gm
Out[•]=
        1.09953

In[•]:= OgmRefErr = 100 (gm - OgmRef) / gm
Out[•]=
        1.09953

In[•]:= OgmCorErr = 100 (gm - OgmCor) / gm
Out[•]=
        1.09953

In[•]:= OgiascErr = 100 (giasc - Ogiasc) / giasc;
```

#### Plot A/ci results

```
In[•]:= fmcc = 10^-6 Table[10 i, {i, 1, 40}];

In[•]:= fmA = Av /. cc → fmcc;

In[•]:= fmAcc = Transpose[{fmcc, fmA}];
        fmAccP = ListPlot[fmAcc, PlotStyle → Black, Joined → True];
        (* True Farquhar model A/ci relation at areole scale *)

In[•]:= OciavgP = ListPlot[{{Oavgci, AkGT}}, PlotStyle → Purple]; (* find avg ci
         from PM and walking down from ciu using giasc from current state *)
```

```
In[•]:= OciavgPref = ListPlot[{{OavgciRef, AkGT}}, PlotStyle → Red];
        (* find avg ci from PM and walking down from ciu using
         a giascref from ref state and assuming does not change. *)

In[•]:= OavgciPCor = ListPlot[{{OavgciCor, AkGT}}, PlotStyle → Magenta];

In[•]:= OcuiCorP = ListPlot[{{OcuiCor, AkGT}}, PlotStyle → Orange];
        (* find ciu from PM and walking up from cil using giasc,ref from ref state. *)

In[•]:= OcuiP = ListPlot[{{Ocui, AkGT}}, PlotStyle → Blue]; (* gas x cui *)

In[•]:= McckMP = ListPlot[{{McckM, AkGT}}, PlotStyle → Green];
        (* Measured A vs actual mean areole average ci*)

In[•]:= MccAvP = ListPlot[{{MccAv, AkGT}}, PlotStyle → Black];
        (* Measured A vs FM Av inverse ci*)

In[•]:= Show[MccAvP, McckMP]
```

Out[•]=

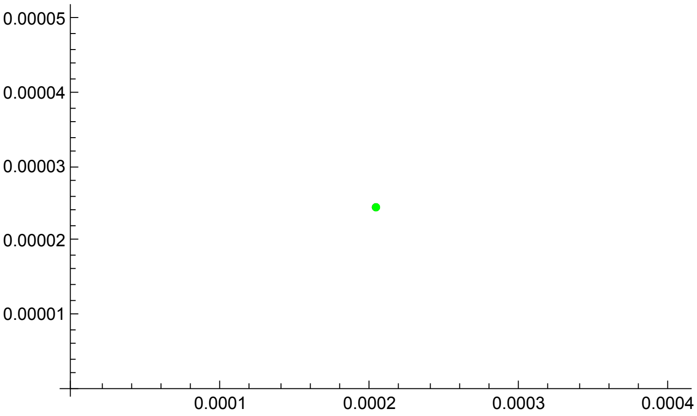


```
In[•]:= Show[fmAccP, OciavgP, OciavgPref, OcuiCorP, OcuiP, OavgciPCor, MccAvP]
```

Out[•]=

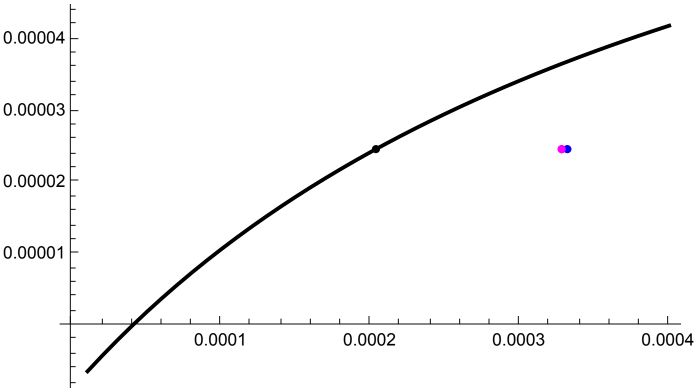

#### Scaled A/ci curves at areole scale: ‘acik’ is areole avg ci and A from solution so should follow FM; aciUk is ciU vs sum of upper and lower fluxes (should be equal to Aksol) but will show deviation from FM to extent lower fluxes non-zero.

```
In[•]:= Acik = Transpose[{10^6 cikM, 10^6 Aksol}];
        AciUk = Transpose[{10^6 ciUk, 10^6 Anum Aktot}];
        AUciUk = Transpose[{10^6 ciUk, 10^6 Anum AUksol}];

In[•]:= AcikP = ListPlot[Acik, PlotStyle → {Red, Thick}];

In[•]:= AciUkP = ListPlot[AciUk, PlotStyle → {Blue, Thick}];

In[•]:= AUciUkP = ListPlot[AUciUk, PlotStyle → {Magenta, Thick}];

In[•]:= scfmAci = Transpose[{10^6 fmcc, 10^6 fmA}];
        scfmAciP = ListPlot[scfmAci, PlotStyle → {Black, Thick}, Joined → True];
        (* True Farquhar model A/ci relation at areole scale *)

In[•]:= scOciavgPref = ListPlot[{{10^6 OavgciRef, 10^6 AkGT}},
           PlotStyle → Red, PlotMarkers → "OpenMarkers"]; (* find avg ci
         from PM and walking down from ciu using a giasc from ref state  *)

In[•]:= scOcuiP = ListPlot[{{10^6 Ocui, 10^6 AkGT}},
           PlotStyle → Blue, PlotMarkers → "OpenMarkers"]; (* gas x cui *)
```

*In[•]:=*

```
Show[scfmAciP, AUciUkP, AciUkP, AcikP, scOcuiP,
 scOciavgPref, PlotRange → All, AxesOrigin → {0, 0},
 AxesStyle → Directive[Black, 28], ImageSize → 600, AspectRatio → 1]
```

*Out[•]=*

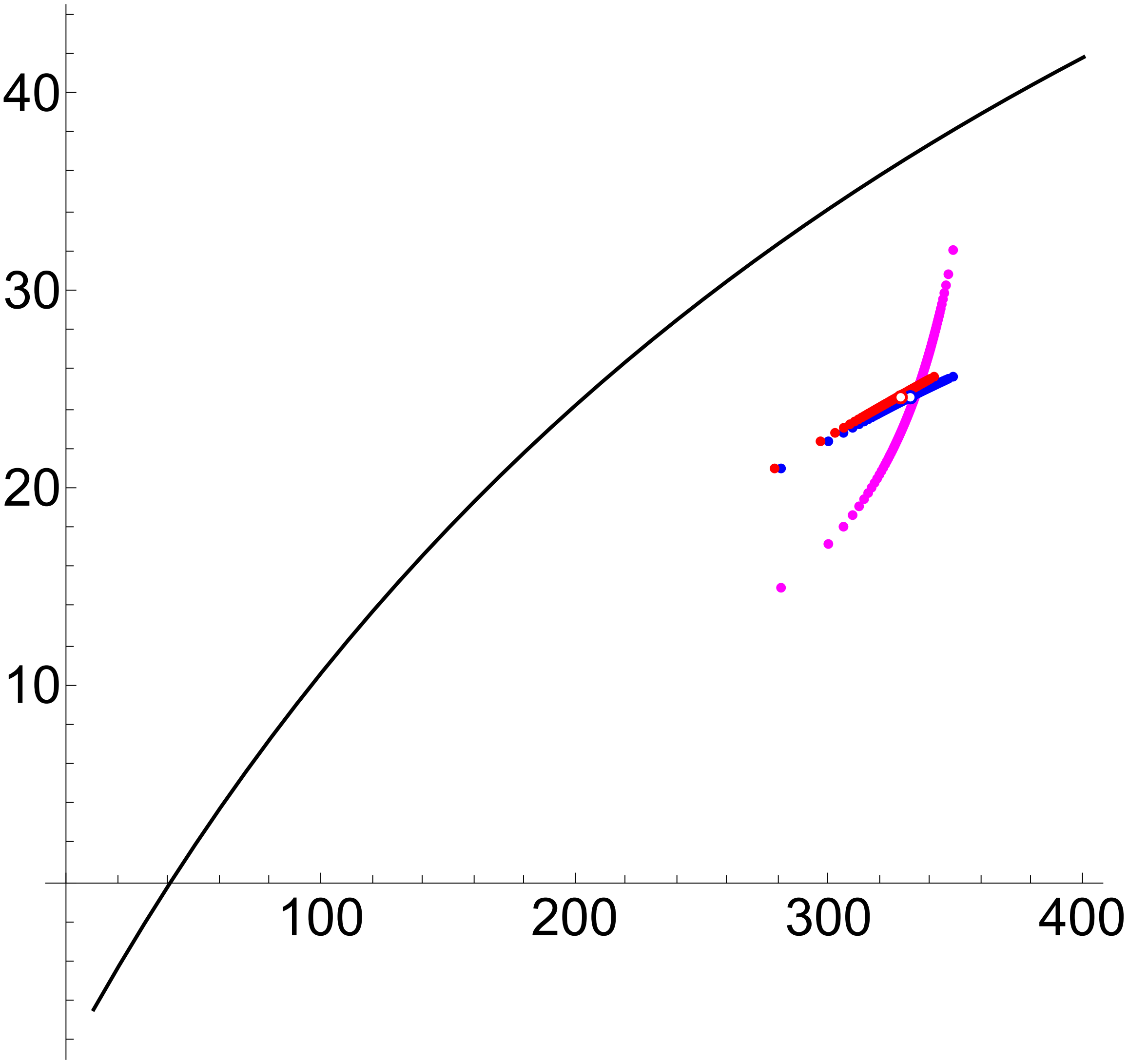



#### Build A Oci_avg curve from all solutions

*In[•]:=*

```
sol〚1〛;
```

*In[•]:=*

```
AllOcui = Table[0, Length[calist]];
AllOavgci = Table[0, Length[calist]];
AllAkGT = Table[0, Length[calist]];
```

*In[•]:=*

```
Do[ca = calist〚j〛;
 Aksol = Ak /. sol〚j〛 /. cu → calist〚j〛;
 fcsol = fc /. sol〚j〛 /. cu → calist〚j〛;
 ciUk = fcsol /. z → 0 /. cu → calist〚j〛;
 ciLk = fcsol /. z → L /. cu → calist〚j〛;
 clow = cl /. sol〚j〛 /. cu → calist〚j〛;
 AkGT = Total[Aksol] / Anum;
 Ocui = cu - 1.6 AkGT / gsET(* Ohmic upper ci*) /. cu → calist〚j〛;
 Oavgci = Ocui - AkGT / (3 Ogiasc);
 AllOcui〚j〛 = Ocui;
 AllOavgci〚j〛 = Oavgci;
 AllAkGT〚j〛 = AkGT;
 OAciu = Transpose[{AllOcui, AllAkGT}];
 OAciavg = Transpose[{AllOavgci, AllAkGT}], {j, 1, Length[calist]}]
```

*In[•]:=*

```
OAciavgP = ListPlot[OAciavg, PlotStyle → Red, Joined → True];
(* State 1 ref curve avg ci PM model and gasx cui *)
OAciuP = ListPlot[OAciu, PlotStyle → Blue, Joined → True];
(* State 1 ref curve gasx cui *)
```

Black line is Farquhar model and areole scale true relation, Red is gas ex A/ci based on Ohmic ci_avg using Ogiasc, Blue is Ohmic A/ciu.

*In[•]:=*

```
Show[OAciuP, fmAccP, OAciavgP, PlotRange → All]
```

*Out[•]=*

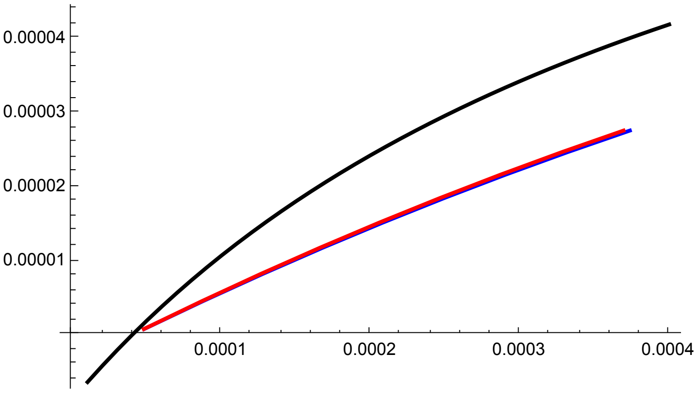


*In[•]:=*

```
Egs = gsu;
```

#### Accumulate Plots: avgciAciP and ciAciP are state 1 ref curves

In[•]:=

```
ToExpression["OAciavgP" <> ToString[Evaluate[State]] <> " = OAciavgP "];
(* Aci curve from state of choice RED *)
ToExpression["OAciuP" <> ToString[Evaluate[State]] <> " = OAciuP "];
(* Aciu curve from state of choice BLUE *)
ToExpression["fmAccP" <> ToString[Evaluate[State]] <> " = fmAccP "];
(* Aci curve Farquhar model for kth areole ci, BLACK *)
ToExpression["OciavgPref" <> ToString[Evaluate[State]] <> " = OciavgPref "];
(* Point data: A vs Ohmic(gas ex) avg ci calculated by Parkhurst
   model from Ocui and assuming giascref from state 1, RED *)
ToExpression["OciavgP" <> ToString[Evaluate[State]] <> " = OciavgP "];
(*Point data: A vs  Ohmic (gas ex) avg ci calculated
   by Parkhurst model all current state measurements, PURPLE *)
ToExpression["OavgciPCor" <> ToString[Evaluate[State]] <> " = OavgciPCor "];
(* Point data: A vs Ohmic(gas ex) avg ci calculated by Parkhurst
   model from OcuiCor and  giascref from state 1, MAGENTA *)
ToExpression["OcuiCorP" <> ToString[Evaluate[State]] <> " = OcuiCorP "]; (* Point
 data: A vs Ohmic (gas ex) upper  ci from giasc walking up from clow, Orange *)
ToExpression["OcuiP" <> ToString[Evaluate[State]] <> " = OcuiP "];
(*Point data: A vs  Ohmic (gas ex) upper  ci, BLUE *)
ToExpression["McckMP" <> ToString[Evaluate[State]] <> " = McckMP "];
(*Point data: A vs true mean areole avg ci, GREEN *)
ToExpression["MccAvP" <> ToString[Evaluate[State]] <> " = MccAvP "];
(*Point data: A vs FM Av inverse ci, BLACK *)
ToExpression["p" <> ToString[Evaluate[State]] <> " = p "];
(* Upper pdf distribution gs *)
ToExpression["pd" <> ToString[Evaluate[State]] <> " = pd "];
(* Lower pdf distribution gs *)
ToExpression["pu" <> ToString[Evaluate[State]] <> " = pu "];
(* Upper areole distribution gs *)
ToExpression["pl" <> ToString[Evaluate[State]] <> " = pl "];
(* Lower areole distribution gs *)
ToExpression["pT" <> ToString[Evaluate[State]] <> " = pT "];
(* Total areole distribution added in parallel gs
 for water loss CO2 gain  and not for inert gas transit *)
ToExpression["pvpd" <> ToString[Evaluate[State]] <> " = pvpd "];
ToExpression["pTk" <> ToString[Evaluate[State]] <> " = pTk "];
```

#### Accumulate Data

*In[●]:=*

```
ToExpression["gmd" <> ToString[Evaluate[State]] <> " = gmd "];
ToExpression["γtd" <> ToString[Evaluate[State]] <> " = γtd "];
ToExpression["Ogias" <> ToString[Evaluate[State]] <> " = Ogias "];
ToExpression["Ogiasc" <> ToString[Evaluate[State]] <> " = Ogiasc "];
ToExpression["OgiascErr" <> ToString[Evaluate[State]] <> " = OgiascErr "];
ToExpression["Odci" <> ToString[Evaluate[State]] <> " = Odci "];
ToExpression["gst" <> ToString[Evaluate[State]] <> " = gst "];
ToExpression["AkGT" <> ToString[Evaluate[State]] <> " = AkGT "];
ToExpression["Egs" <> ToString[Evaluate[State]] <> " = Egs "];
ToExpression["LFA" <> ToString[Evaluate[State]] <> " = LFA "];
ToExpression["LFAErr" <> ToString[Evaluate[State]] <> " = LFAErr "];
ToExpression["ciAvgRefErr" <> ToString[Evaluate[State]] <> " = ciAvgRefErr "];
ToExpression["ciAvgCorErr" <> ToString[Evaluate[State]] <> " = ciAvgCorErr "];
ToExpression["ciUErr" <> ToString[Evaluate[State]] <> " = ciUErr "];
ToExpression["ciLErr" <> ToString[Evaluate[State]] <> " = ciLErr "];
ToExpression["ciUCorErr" <> ToString[Evaluate[State]] <> " = ciUCorErr "];
ToExpression["gsuErr" <> ToString[Evaluate[State]] <> " = gsuErr "];
ToExpression["gsuCorErr" <> ToString[Evaluate[State]] <> " = gsuCorErr "];
ToExpression["NRMSEU" <> ToString[Evaluate[State]] <> " = NRMSEU "];
ToExpression["NRMSEL" <> ToString[Evaluate[State]] <> " = NRMSEL "];
ToExpression["RMSEU" <> ToString[Evaluate[State]] <> " = RMSEU "];
ToExpression["RMSEL" <> ToString[Evaluate[State]] <> " = RMSEL "];
ToExpression["NOdci" <> ToString[Evaluate[State]] <> " = NOdci "];
ToExpression["OgmErr" <> ToString[Evaluate[State]] <> " = OgmErr "];
ToExpression["OgmRefErr" <> ToString[Evaluate[State]] <> " = OgmRefErr "];
ToExpression["OgmCorErr" <> ToString[Evaluate[State]] <> " = OgmCorErr"];
ToExpression["MgmkErr" <> ToString[Evaluate[State]] <> " = MgmkErr "];
ToExpression["MgiasckErr" <> ToString[Evaluate[State]] <> " = MgiasckErr"];
ToExpression["gsET" <> ToString[Evaluate[State]] <> " = gsET "];
ToExpression["VPDM" <> ToString[Evaluate[State]] <> " = VPDM "];
ToExpression["gsETErr" <> ToString[Evaluate[State]] <> " = gsETErr"];
ToExpression["gsErr" <> ToString[Evaluate[State]] <> " = gsErr"];
```

### 2. Create bimodal distribution of stomatal conductances as function of instances on y axis

#### Specify upper and lower gs distributions (normalized to leaf area), alignment (1,0), and # of areoles for discretization (Anum)

*In[•]:=*

```
State = 2;
align = alignlist〚State〛;
(* set alighment to 1 for upper low matched to lower low gs,
or 0 for upper low matched to lower high gs *)
(* number of areoles *)
```

*In[•]:=*

```
ToExpression["γu=" <> "Dsu" <> ToString[Evaluate[State]]]
```

*Out[•]=*

$$1.32981\, e^{-22.2222\,(-0.7+x)^2} + 1.32981\, e^{-22.2222\,(-0.5+x)^2}$$

*In[•]:=*

```
ToExpression["γl=" <> "Dsl" <> ToString[Evaluate[State]]]
```

*Out[•]=*

$$1.32981\, e^{-22.2222\,(-0.7+x)^2} + 1.32981\, e^{-22.2222\,(-0.5+x)^2}$$

#### Find normalization condition: Laisk eq 4 such that y axis is proportion of all stomata/leaf area characterized by that conductance value given by the x axis

*In[•]:=*

$$\text{norm} = \text{Re}\left[\int_0^\infty \gamma u \, dx\right]$$

*Out[•]=*

0.999785

*In[•]:=*

$$\gamma un = \gamma u / \text{norm}$$

*Out[•]=*

$$1.00022 \left(1.32981\, e^{-22.2222\,(-0.7+x)^2} + 1.32981\, e^{-22.2222\,(-0.5+x)^2}\right)$$

*In[•]:=*

$$\text{Re}\left[\int_0^\infty \gamma un \, dx\right]$$

*Out[•]=*

1.

```
In[•]:= p = Plot[ɣun, {x, 0, xrange}, PlotRange → All, PlotStyle → {clist〚State〛, Thick}]
```

Out[•]=

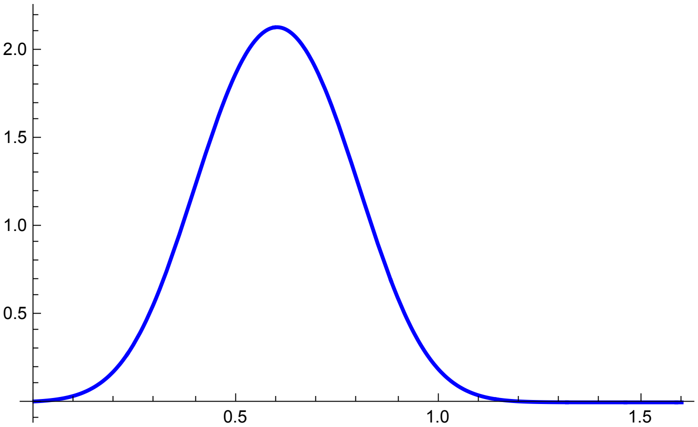


##### What is the mean values of this distribution of conductances?

In[•]:= $\text{gsu} = \text{Re}\left[\int_0^{\infty} \gamma\text{un}\; x \, dx\right]$

Out[•]=

0.600138

#### Total Conductance two sides plus $\gamma$m (inert gas experiment): find apparent gias from inert gas experiment

##### Try to discretize gs; first find the bounding gs values from low to high that describe equal fractions of leaf area

```
In[•]:= Clear[y]
```

```
In[•]:= gint = Table[0, Anum];
```

```
In[•]:= areole = Table[0, Anum];
```

In[•]:= $\text{Do}\Big[\text{sol} = \text{NSolve}\left[\int_0^{y} \gamma\text{un} \, dx == i / \text{Anum}, y, \text{Reals}\right];$

```
areole〚i〛 = i / Anum - (i - 1) / Anum;
y = y /. sol;
gint〚i〛 = y〚1〛;
Clear[y], {i, 1, Anum - 1}]
```

In[•]:= $\text{SolL} = \text{NSolve}\left[\int_0^{y} \gamma\text{un} \, dx == .99999, y, \text{Reals}\right]$

Out[•]=

{{y → 1.31618}}

*In[●]:=*

```
yL = y /. SolL
```

*Out[●]=*

```
{1.31618}
```

*In[●]:=*

```
gint〚Anum〛 = yL〚1〛
```

*Out[●]=*

```
1.31618
```

##### Find the average value of gs for each of these intervals

*In[●]:=*

```
gdisc = Table[0, Length[gint]];
```

*In[●]:=*

$$\text{gdisc}[\![1]\!] = \text{Re}\left[\int_0^{\text{gint}[\![1]\!]} \gamma\text{un}\; x \, dx\right]$$

*Out[●]=*

```
0.00141145
```

*In[●]:=*

$$\text{Do}\left[\text{gdisc}[\![i]\!] = \text{Re}\left[\int_{\text{gint}[\![i-1]\!]}^{\text{gint}[\![i]\!]} \gamma\text{un}\; x \, dx\right], \{i, 2, \text{Anum}\}\right]$$

##### gdisc are the average conductances for each equal area patch of areole (1/L): sum them up to find the global average (equal weights add to 1)

*In[●]:=*

$$\sum_{i=1}^{\text{Anum}} \text{gdisc}[\![i]\!]$$

*Out[●]=*

```
0.600124
```

---

#### Lower surface

##### Find normalization condition: Laisk eq 4 such that y axis is proportion of all stomata/leaf area characterized by that conductance value given by the x axis

*In[●]:=*

$$\text{norm} = \text{Re}\left[\int_0^{\infty} \gamma\text{l} \, dx\right]$$

*Out[●]=*

```
0.999785
```

*In[●]:=*

```
γln = γl / norm
```

*Out[●]=*

$$1.00022 \left(1.32981\, e^{-22.2222\,(-0.7+x)^2} + 1.32981\, e^{-22.2222\,(-0.5+x)^2}\right)$$

*In[•]:=* $\mathbf{Re}\left[\int_0^\infty \gamma\text{ln}\, dx\right]$

*Out[•]=*

1.

*In[•]:=*

```
pd = Plot[-γln, {x, 0, xrange}, PlotStyle → {clist〚State〛, Thick}, PlotRange → All]
```

*Out[•]=*

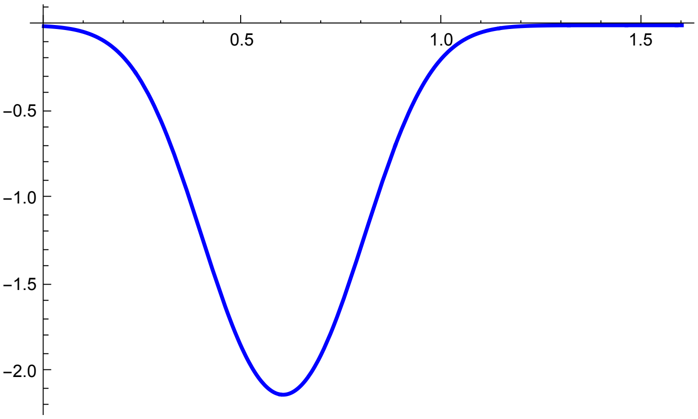


#### What is the mean values of this distribution of conductances?

*In[•]:=* $\text{gsl} = \text{Re}\left[\int_0^\infty \gamma\text{ln}\, x\, dx\right]$

*Out[•]=*

0.600138

#### Try to discretize gs; first find the bounding gs values from low to high that describe equal fractions of leaf area

*In[•]:=*

```
Clear[y]
```

*In[•]:=*

```
gintl = Table[0, Anum];
```

*In[•]:=*

```
areole = Table[0, Anum];
```

*In[•]:=* $\text{Do}\Big[\text{sol} = \text{NSolve}\left[\int_0^y \gamma\text{ln}\, dx == i / \text{Anum}, y, \text{Reals}\right];$

```
areole〚i〛 = i / Anum - (i - 1) / Anum;
y = y /. sol;
gintl〚i〛 = y〚1〛;
Clear[y], {i, 1, Anum - 1}]
```

*In[•]:=* $\text{SolL} = \text{NSolve}\left[\int_0^y \gamma\text{ln}\, dx == .99999, y, \text{Reals}\right]$

*Out[•]=*

{{y → 1.31618}}

*In[•]:=*

```
yL = y /. SolL
```

*Out[•]=*

```
{1.31618}
```

*In[•]:=*

```
gintl〚Anum〛 = yL〚1〛
```

*Out[•]=*

```
1.31618
```

#### Find the average value of gs for each of these intervals

*In[•]:=*

```
gdiscL = Table[0, Length[gint]];
```

*In[•]:=*

```
gdiscl = Table[0, Length[gint]];
```

*In[•]:=*

$$\text{gdiscL}[\![1]\!] = \text{Re}\left[\int_0^{\text{gintl}[\![1]\!]} \gamma\text{ln x}\, dx\right]$$

*Out[•]=*

```
0.00141145
```

*In[•]:=*

$$\text{Do}\left[\text{gdiscL}[\![i]\!] = \text{Re}\left[\int_{\text{gintl}[\![i-1]\!]}^{\text{gintl}[\![i]\!]} \gamma\text{ln x}\, dx\right], \{i, 2, \text{Anum}\}\right]$$

#### gdisc are the average conductances for each equal area patch of areole (1/L): sum them up to find the global average (equal weights add to 1)

*In[•]:=*

$$\sum_{i=1}^{\text{Anum}} \text{gdiscL}[\![i]\!]$$

*Out[•]=*

```
0.600124
```

#### Both gdisc gdiscL run low to high: To invert gdiscl for unaligned, or preserve order for aligned

```
In[•]:= AvkMcc = 10^6 Av /. cc → cckM /. cu → calist〚8〛; (* areole scale Farquhar model *)
```

##### Find totals at leaf level for different representations of total A

*In[•]:=*

```
10^6 Total[Aksol] / Anum (* Areole  solutions for Ak *)
```

*Out[•]=*

```
24.5513
```

*In[•]:=*

```
10^6 Total[Aktot] (* Sum upper and lower CO2 fluxes for each areole *)
```

*Out[•]=*

```
24.5513
```

*In[•]:=*

```
Total[AvkMcc] / Anum
 (* Areole scale Farquahr model mean, should be exactly Aktot *)
```

*Out[•]=*

```
24.5513
```

*In[•]:=*

```
10^6 Av /. cc → Total[cckM] / Anum
   (* Farquhar model inverted at leaf scale based on average areole mean ci *)
```

*Out[•]=*

```
24.5633
```

##### Check upper and lower individual areole fluxes of CO2: ‘LFA’ is total absolute fluxes from lower surface as index of how out of EQ ind areoles are.

*In[•]:=*

```
AUksol = Table[0, Anum];
ALksol = Table[0, Anum];
Do[AUksol〚i〛 = gdisc〚i〛/1.6 (cu - ciUk〚i〛) /. cu → calist〚8〛, {i, 1, Anum}];
Do[ALksol〚i〛 = gdiscl〚i〛/1.6 (clow - ciLk〚i〛), {i, 1, Anum}];
AUksol 10^6 Anum;
ALksol 10^6 Anum;
(AUksol + ALksol) 10^6 Anum;
Total[ALksol] (* Expected value zero *)
LFA = Total[Abs[ALksol]] 10^6
```

*Out[•]=*

$2.5411 \times 10^{-21}$

*Out[•]=*

```
2.36391
```

*In[•]:=*

```
LFAErr = 100 LFA / (Total[(AUksol + ALksol)] 10^6 )
```

*Out[•]=*

```
9.62848
```

#### Energy balance at areole scale: simple balance of dominant terms: absorbed radiation, sensible and latent heat: RN=H+$\lambda$E. As the areole heats up, driving

force increases but so does H, leading to inhomogenous Ek.

This is for amphi leaf with same external mole fraction of water vapor on both sides, so just add upper and lower surface areole conductances in parallel and double BL conductance.

```
In[•]:= ETk = Table[0, Anum];

In[•]:= ETUk = Table[0, Anum];
        ETLk = Table[0, Anum];

In[•]:= dXk = Table[0, Anum];
        VPDk = Table[0, Anum];
        Tk = Table[0, Anum];
        RNk = Table[RN, Anum]; (* solving energy balance on leaf area basis *)

In[•]:= H = Table[0, Anum];

In[•]:= Do[Tk〚i〛 = Tl /. FindRoot[RNk〚i〛 ==
              λ ((((1 / (Anum gdisc〚i〛) + δ / cD) ^ -1) + (1 / (Anum gdiscl〚i〛) + δ / cD) ^ -1))
                (χ[1, Tl] - χa) + 2 kvh / δ (Tl - Ta),
             {Tl, Ta}, MaxIterations → 200], {i, 1, Anum}]

In[•]:= Do[dXk〚i〛 = (χ[1, Tk〚i〛] - χa), {i, 1, Anum}];

In[•]:= Do[ETk〚i〛 =
          dXk〚i〛 ((((1 / (Anum gdisc〚i〛) + δ / cD) ^ -1) + (1 / (Anum gdiscl〚i〛) + δ / cD) ^ -1)), {i,
          1, Anum}]

In[•]:= Do[ETUk〚i〛 = dXk〚i〛 ((1 / (Anum gdisc〚i〛) + δ / cD) ^ -1), {i, 1, Anum}]

In[•]:= Do[ETLk〚i〛 = dXk〚i〛 ((1 / (Anum gdiscl〚i〛) + δ / cD) ^ -1), {i, 1, Anum}]

In[•]:= Do[H〚i〛 = 2 kvh / δ (Tk〚i〛 - Ta), {i, 1, Anum}]

In[•]:= Do[VPDk〚i〛 = dXk〚i〛 Patm 10 ^ -3, {i, 1, Anum}]
```

In[•]:= $dXM = (1 / Anum) \sum_{i=1}^{Anum} dXk[\![i]\!]$

Out[•]=

0.00829559

In[•]:= $VPDM = (1 / Anum) \sum_{i=1}^{Anum} VPDk[\![i]\!]$

Out[•]=

0.840343

#### Find effective upper surface GX gs from upper mean E and mean driving force dX; compare to gsu

*In[•]:=*

$$\mathbf{ETM = (1 / Anum) \sum_{i=1}^{Anum} ETUk[\![i]\!]}$$

*Out[•]=*

0.003663

*In[•]:=*

$$\mathbf{gsET = \left(\frac{dXM}{ETM} - \frac{\delta}{cD}\right) \wedge -1}$$

*Out[•]=*

0.566669

*In[•]:=* **gsu – gsET**

*Out[•]=*

0.033455

#### Find effective lower surface GX gs from upper mean E and mean driving force dX; compare to gsl

*In[•]:=*

$$\mathbf{ETLM = (1 / Anum) \sum_{i=1}^{Anum} ETLk[\![i]\!]}$$

*Out[•]=*

0.003663

*In[•]:=*

$$\mathbf{gslET = \left(\frac{dXM}{ETLM} - \frac{\delta}{cD}\right) \wedge -1}$$

*Out[•]=*

0.566669

*In[•]:=* **gsl – gslET**

*Out[•]=*

0.033455

##### EB plots of VPD and Temperature across areoles

*In[•]:=*

```
pvpd = ListPlot[VPDk,  PlotStyle → clist⟦State⟧]
```

*Out[•]=*

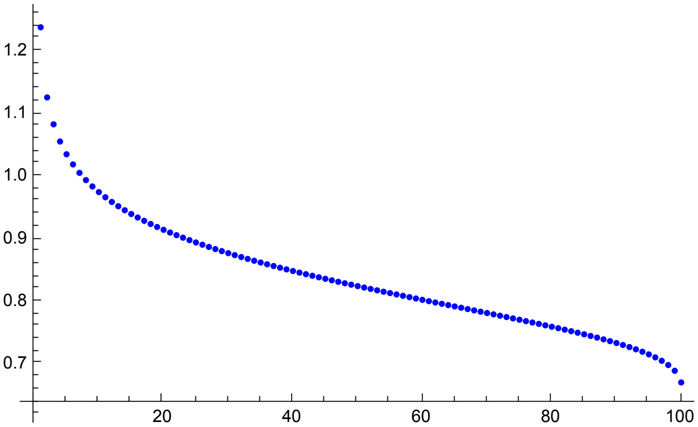


*In[•]:=*

```
pTk = ListPlot[Tk - 273.15, PlotStyle → clist⟦State⟧]
```

*Out[•]=*

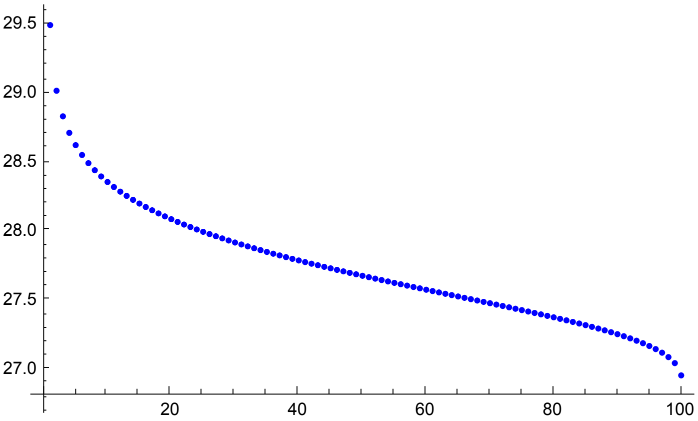


---

#### Find Ohmic Equivalent terms as observed by gas exchange, or as corrected by giascref from prior experiment (O_Ref) or giascRef and walked up from CiL==CL (O_Cor).

#### Note that nice to show that 1D average Ohmic framework holds for calculations that involve avg c co2

#### concentrations, homogenous conductances (giasc, gm) even if A non-homogenous?

#### That is, if ciu=cu-A/gsu is broken and ciu not equal to mean areole ciu Mciuk, does Mciavg=Mciuk-AkGT/3 giasc? Or, does InvFM(MAk)=Mcck=Mciuk-MAk(1/(3 giasc)+1/gm)? In Words: Does inverse model of mean A give a cc equal to the mean cc across all areoles, and is this equal to the mean ciu across all areoles expected from the drop in Co2 from mean A and true gias,c and gm?

```
In[•]:= AkGT = Total[Aktot];
        (* Gas ex measures total CO2 flux into leaf: for some experiments lower
           is net zero aso thia represents total CO2 into upper surface *)
```

##### Ohmic model ci,u based on observed upper surface GX inferences (AkGT, gsET)

```
In[•]:= Ocui = cu - 1.6 AkGT / gsET /. cu → calist〚8〛
Out[•]=
        0.000330679
```

##### Ohmic ci,l based on zero lower net flux

```
In[•]:= Ocli = clow ; (* Ohmic lower ci*)
```

##### Delta ci from Ohmic models

```
In[•]:= Odci = Ocui - Ocli; (*Ohmic delta ci through leaf*)
```

##### Find Ohmic gias in water units from Parkhurst model of ci with uptake from one surface

```
In[•]:= ORiasc = 2 Odci / AkGT (* Ohmic IAS Res to co2 based on Parkhurst idea that for
            homogeneous uptake through thickness avg co2 mol travels half distance *)
Out[•]=
        0.373696
```

```
In[•]:= Ogiasc = 1 / ORiasc (* compare to giasc *)
Out[•]=
        2.67597

In[•]:= ORias = ORiasc / 1.6 (* Ohmic IAS Res to H2O*)
Out[•]=
        0.23356

In[•]:= Ogias = 1 / ORias (* Ohmic gias for water, compare to gias *)
Out[•]=
        4.28156

In[•]:= Oavgci = Ocui - AkGT / (3 Ogiasc)
Out[•]=
        0.000327621
```

##### Ohmic average ci and cui computed using ‘true’ reference giasc

##### State 1 only: Set giascref value to current giasc

```
In[•]:= OgiascRef = If[State == 1, Ogiasc, OgiascRef] (* Set ref value for remaining sims *)
Out[•]=
        2.1664

In[•]:= OcuiCor = clow + AkGT / (2 OgiascRef)
           (* Ohmic upper ci 'corrected' for unsat with reference state Ogiasc *)
Out[•]=
        0.000331758

In[•]:= OavgciRef = Ocui - AkGT / (3 OgiascRef)
           (* Ohmic avg ci using a giascref measured in first state and assumed
             constant - but if mde this correction would also correct cui, as below *)
Out[•]=
        0.000326901

In[•]:= OavgciCor = OcuiCor - AkGT / (3 OgiascRef)
           (* Ohmic avg ci 'corrected' for unsat with reference state giasc *)
Out[•]=
        0.000327981
```

#### Areole (true) ci measures and aggregates (mean across areoles ))

```
In[•]:= ciukM = Total[ciUk] / Anum;

In[•]:= cilkM = Total[ciLk] / Anum;

In[•]:= McckM = Total[cckM] / Anum ; (* mean of cc's across areoles *)

In[•]:= McikM = Total[cikM] / Anum; (* mean of average ci's across areoles *)
```

```
In[•]:= dcikM = Total[dcik] / Anum; (* average dci across all areoles *)

In[•]:= Mgmk = AkGT / (McikM - McckM)
Out[•]=
        0.2

In[•]:= Mgiasck = AkGT / (3 (ciukM - McikM))
Out[•]=
        1.57031

In[•]:= MgmkErr = (gm - Mgmk) / gm;
        MgiasckErr = (giasc - Mgiasck) / giasc;
```

#### Inverse modeling of Ohmic avg ci, ciu, cc from true FM fed A averaged across leaf surface and true gm, giasc compared to areole mean quantities:<br>Expected to hold for all sims (Check) as products of areole specific properties with constants (gm, giasc) should be well-behaved.

```
In[•]:= MccAv = cc /. FindRoot[AkGT == Av, {cc, McckM}]
Out[•]=
        0.000202631

In[•]:= MciAv = MccAv + AkGT / gm
Out[•]=
        0.000325388

In[•]:= MciAVErr = 100 (McikM - MciAv) / McikM
Out[•]=
        0.0324835

In[•]:= MciuAv = MciAv + AkGT / (3 giasc)
Out[•]=
        0.000330599

In[•]:= MciuAvErr = 100 (ciukM - MciuAv) / ciukM
Out[•]=
        0.0319716
```

#### Ohmic gm inference based on current observed gias,c AkGT and inverted FM to get Ohmic cc (MccAv)

```
In[•]:= Ogm = AkGT / (Oavgci - MccAv) (* Allows giasc to change in reponse to info about
           dci from zero net lower flux and so absorb error: expect compensates *)
Out[•]=
        0.196426
```

#### Ohmic gm from Ocui and gias,c corrected back to ref state

```
In[•]:= OgmRef = AkGT / (OavgciRef – MccAv) (* using ref state from
          first run should lead to large errors as distribution changes *)
Out[•]=
        0.197563
```

#### Ohmic gm from cui walked up from cL and gias,c corrected back to ref state

```
In[•]:= OgmCor = AkGT / (OavgciCor – MccAv)
Out[•]=
        0.195863
```

#### Ohmic errors relative to true areole means: This comparison is valid if areole means behave well above

```
In[•]:= ciAvgRefErr = 100 (MciAv – OavgciRef) / MciAv
          (* Percent error of average ci walked down from Ociu and ref giasc *)
Out[•]=
        –0.465277
```

```
In[•]:= ciAvgCorErr = 100 (MciAv – OavgciCor) / MciAv
          (* Percent error of average ci walked down from OciuCor and ref giasc *)
Out[•]=
        –0.796886
```

```
In[•]:= ciUErr =  100 (ciukM – Ocui) / ciukM
          (* Percent error of upper ci calculated gas ex vs true areole mean value *)
Out[•]=
        0.00778486
```

```
In[•]:= ciLErr = 100 (cilkM – Ocli) / cilkM
Out[•]=
        –0.992364
```

```
In[•]:= ciUCorErr =
         100 (ciukM – OcuiCor) / ciukM (* Error in ciu walked up from clow with giascref *)
Out[•]=
        –0.318493
```

```
In[•]:= gsuErr = 100 (gsu - (1.6 AkGT / (cu - MciuAv))) / gsu /.
          cu → calist〚8〛 (* Percent error in gsu relative to value that gives correct
            Fm expected value in OHmic calculation: gsu is true average for surface,
           but as it is variable at areole level and A is too so the ratio of the
            averages misbehaves. Suppressing as not sure makes sense to show? *)
Out[•]=
        5.68351

In[•]:= gsErr = 100 (gsET - gsu) / gsu (* Error in apparent gsET vs true gsu *)
Out[•]=
        -5.57468

In[•]:= gsuCorErr =
         100 (gsu - (1.6 AkGT / (cu - OcuiCor))) / gsu /. cu → calist〚8〛 (*error in inferenece
            of gsu based on correcting from lower surface with ref giasc *)
Out[•]=
        4.08166

In[•]:= NOdci = Odci / dcikM (* cui-clow relative to true mean areole dci *)
Out[•]=
        0.586819

In[•]:= OgmErr = 100 (gm - Ogm) / gm
Out[•]=
        1.78679

In[•]:= OgmRefErr = 100 (gm - OgmRef) / gm
Out[•]=
        1.21827

In[•]:= OgmCorErr = 100 (gm - OgmCor) / gm
Out[•]=
        2.06859

In[•]:= OgiascErr = 100 (giasc - Ogiasc) / giasc;
```

#### Plot A/ci results

```
In[•]:= fmcc = 10^-6 Table[10 i, {i, 1, 40}];

In[•]:= fmA = Av /. cc → fmcc;

In[•]:= fmAcc = Transpose[{fmcc, fmA}];
        fmAccP = ListPlot[fmAcc, PlotStyle → Black, Joined → True];
        (* True Farquhar model A/ci relation at areole scale *)

In[•]:= OciavgP = ListPlot[{{Oavgci, AkGT}}, PlotStyle → Purple]; (* find avg ci
         from PM and walking down from ciu using giasc from current state *)
```

```
In[•]:= OciavgPref = ListPlot[{{OavgciRef, AkGT}}, PlotStyle → Red];
        (* find avg ci from PM and walking down from ciu using
         a giascref from ref state and assuming does not change. *)

In[•]:= OavgciPCor = ListPlot[{{OavgciCor, AkGT}}, PlotStyle → Magenta];

In[•]:= OcuiCorP = ListPlot[{{OcuiCor, AkGT}}, PlotStyle → Orange];
        (* find ciu from PM and walking up from cil using giasc,ref from ref state. *)

In[•]:= OcuiP = ListPlot[{{Ocui, AkGT}}, PlotStyle → Blue]; (* gas x cui *)

In[•]:= McckMP = ListPlot[{{McckM, AkGT}}, PlotStyle → Green];
        (* Measured A vs actual mean areole average ci*)

In[•]:= MccAvP = ListPlot[{{MccAv, AkGT}}, PlotStyle → Black];
        (* Measured A vs FM Av inverse ci*)

In[•]:= Show[MccAvP, McckMP]
```

Out[•]=

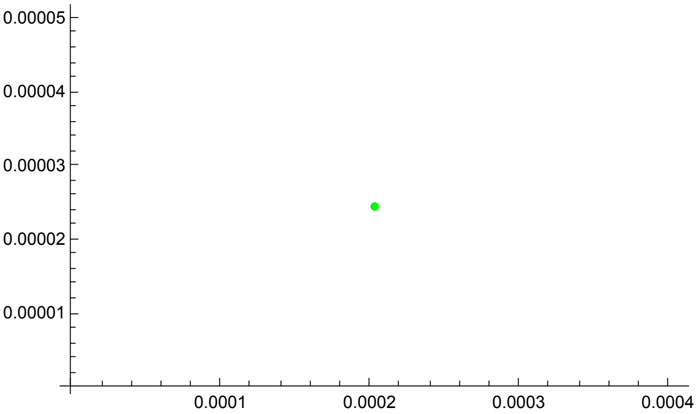


```
In[•]:= Show[fmAccP, OciavgP, OciavgPref, OcuiCorP, OcuiP, OavgciPCor, MccAvP]
```

Out[•]=

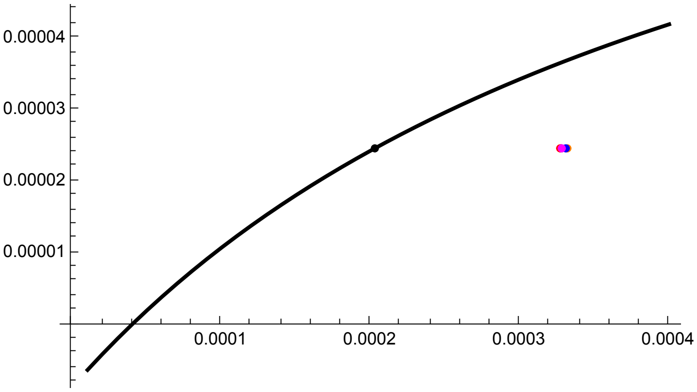

##### Scaled A/ci curves at areole scale: ‘acik’ is areole avg ci and A from solution so should follow FM; aciUk is ciU vs sum of upper and lower fluxes (should be equal to Aksol) but will show deviation from FM to extent lower fluxes non-zero.

```
In[•]:= Acik = Transpose[{10^6 cikM, 10^6 Aksol}];
        AciUk = Transpose[{10^6 ciUk, 10^6 Anum Aktot}];
        AUciUk = Transpose[{10^6 ciUk, 10^6 Anum AUksol}];

In[•]:= AcikP = ListPlot[Acik, PlotStyle → {Red, Thick}];

In[•]:= AciUkP = ListPlot[AciUk, PlotStyle → {Blue, Thick}];

In[•]:= AUciUkP = ListPlot[AUciUk,  PlotStyle → {Magenta, Thick}];

In[•]:= scfmAci = Transpose[{10^6 fmcc, 10^6 fmA}];
        scfmAciP = ListPlot[scfmAci, PlotStyle → {Black, Thick}, Joined → True];
        (* True Farquhar model A/ci relation at areole scale *)

In[•]:= scOciavgPref = ListPlot[{{10^6 OavgciRef, 10^6 AkGT}},
           PlotStyle → Red, PlotMarkers → "OpenMarkers"]; (* find avg ci
         from PM and walking down from ciu using a giasc from ref state  *)

In[•]:= scOcuiP = ListPlot[{{10^6 Ocui, 10^6 AkGT}},
           PlotStyle → Blue, PlotMarkers → "OpenMarkers"]; (* gas x cui *)
```

*In[•]:=*

```
Show[scfmAciP, AUciUkP, AciUkP, AcikP, scOcuiP,
 scOciavgPref, PlotRange → All, AxesOrigin → {0, 0},
 AxesStyle → Directive[Black, 28], ImageSize → 600, AspectRatio → 1]
```

*Out[•]=*

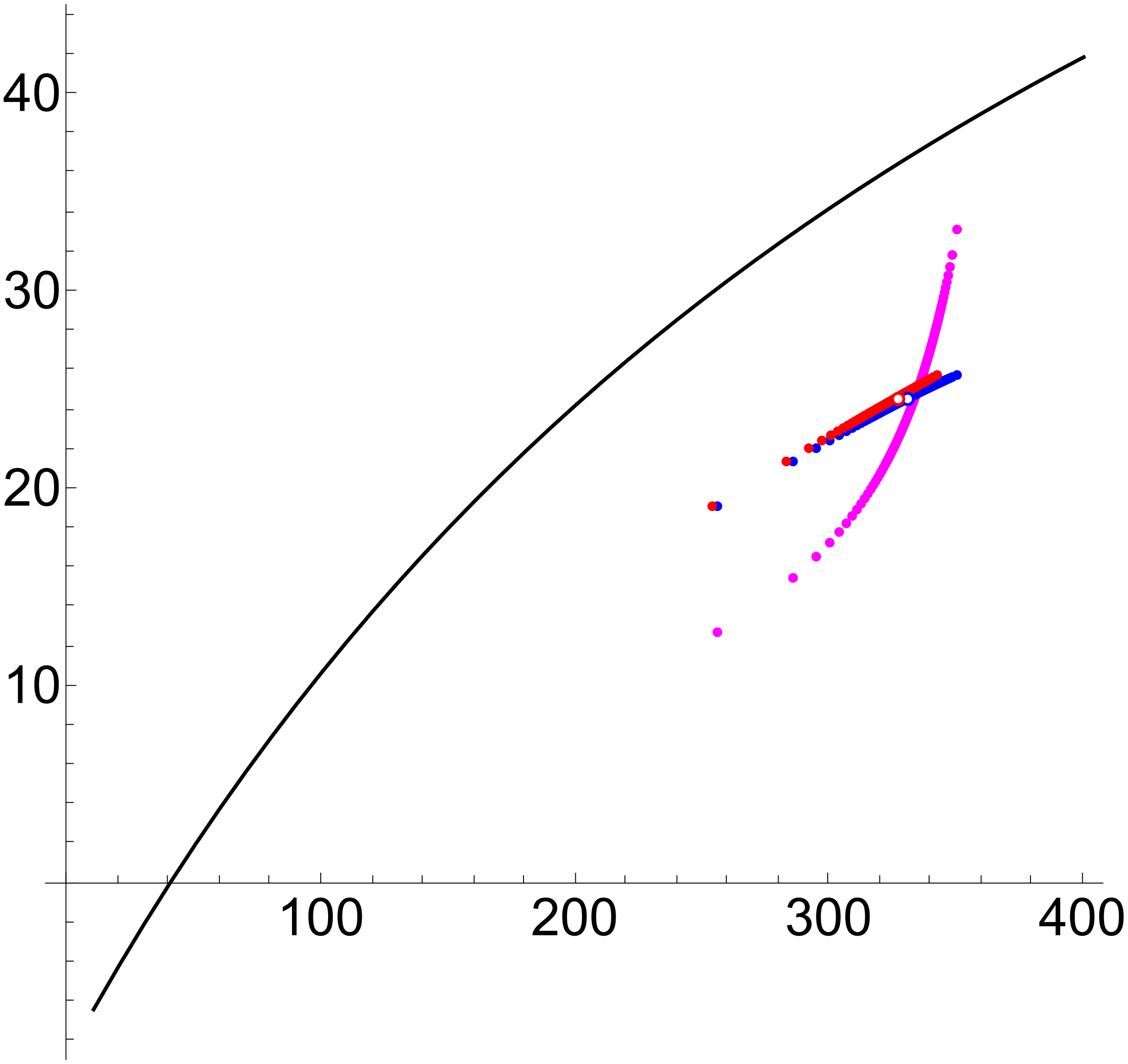


#### Build A Oci_avg curve from all solutions

*In[•]:=*

```
sol〚1〛;
```

*In[•]:=*

```
AllOcui = Table[0, Length[calist]];
AllOavgci = Table[0, Length[calist]];
AllAkGT = Table[0, Length[calist]];
```

*In[•]:=*

```
Do[ca = calist⟦j⟧;
 Aksol = Ak /. sol⟦j⟧ /. cu → calist⟦j⟧;
 fcsol = fc /. sol⟦j⟧ /. cu → calist⟦j⟧;
 ciUk = fcsol /. z → 0 /. cu → calist⟦j⟧;
 ciLk = fcsol /. z → L /. cu → calist⟦j⟧;
 clow = cl /. sol⟦j⟧ /. cu → calist⟦j⟧;
 AkGT = Total[Aksol] / Anum;
 Ocui = cu - 1.6 AkGT / gsET (* Ohmic upper ci*) /. cu → calist⟦j⟧;
 Oavgci = Ocui - AkGT / (3 Ogiasc);
 AllOcui⟦j⟧ = Ocui;
 AllOavgci⟦j⟧ = Oavgci;
 AllAkGT⟦j⟧ = AkGT;
 OAciu = Transpose[{AllOcui, AllAkGT}];
 OAciavg = Transpose[{AllOavgci, AllAkGT}], {j, 1, Length[calist]}]
```

*In[•]:=*

```
OAciavgP = ListPlot[OAciavg, PlotStyle → Red, Joined → True];
(* State 1 ref curve avg ci PM model and gasx cui *)
OAciuP = ListPlot[OAciu, PlotStyle → Blue, Joined → True];
(* State 1 ref curve gasx cui *)
```

Black line is Farquhar model and areole scale true relation, Red is gas ex A/ci based on Ohmic ci_avg using Ogiasc, Blue is Ohmic A/ciu.

*In[•]:=*

```
Show[OAciuP, fmAccP, OAciavgP, PlotRange → All]
```

*Out[•]=*

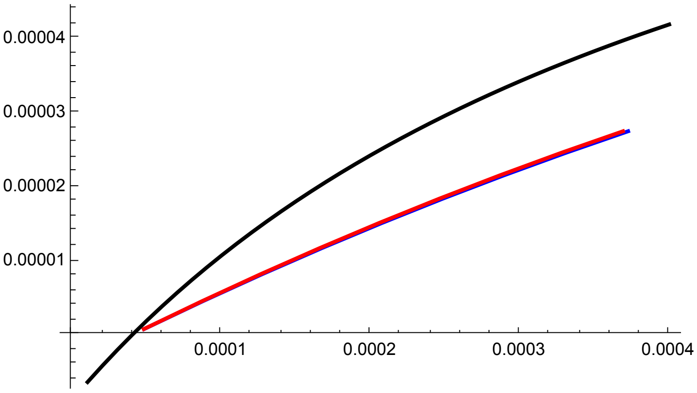


*In[•]:=*

```
Egs = gsu;
```

#### Accumulate Plots: avgciAciP and ciAciP are state 1 ref curves

```
In[ ]:= ToExpression["OAciavgP" <> ToString[Evaluate[State]] <> " = OAciavgP "];
(* Aci curve from state of choice RED *)
ToExpression["OAciuP" <> ToString[Evaluate[State]] <> " = OAciuP "];
(* Aciu curve from state of choice BLUE *)
ToExpression["fmAccP" <> ToString[Evaluate[State]] <> " = fmAccP "];
(* Aci curve Farquhar model for kth areole ci, BLACK *)
ToExpression["OciavgPref" <> ToString[Evaluate[State]] <> " = OciavgPref "];
(* Point data: A vs Ohmic(gas ex) avg ci calculated by Parkhurst
   model from Ocui and assuming giascref from state 1, RED *)
ToExpression["OciavgP" <> ToString[Evaluate[State]] <> " = OciavgP "];
(*Point data: A vs  Ohmic (gas ex) avg ci calculated
   by Parkhurst model all current state measurements, PURPLE *)
ToExpression["OavgciPCor" <> ToString[Evaluate[State]] <> " = OavgciPCor "];
(* Point data: A vs Ohmic(gas ex) avg ci calculated by Parkhurst
   model from OcuiCor and  giascref from state 1, MAGENTA *)
ToExpression["OcuiCorP" <> ToString[Evaluate[State]] <> " = OcuiCorP "]; (* Point
 data: A vs Ohmic (gas ex) upper  ci from giasc walking up from clow, Orange *)
ToExpression["OcuiP" <> ToString[Evaluate[State]] <> " = OcuiP "];
(*Point data: A vs  Ohmic (gas ex) upper  ci, BLUE *)
ToExpression["McckMP" <> ToString[Evaluate[State]] <> " = McckMP "];
(*Point data: A vs true mean areole avg ci, GREEN *)
ToExpression["MccAvP" <> ToString[Evaluate[State]] <> " = MccAvP "];
(*Point data: A vs FM Av inverse ci, BLACK *)
ToExpression["p" <> ToString[Evaluate[State]] <> " = p "];
(* Upper pdf distribution gs *)
ToExpression["pd" <> ToString[Evaluate[State]] <> " = pd "];
(* Lower pdf distribution gs *)
ToExpression["pu" <> ToString[Evaluate[State]] <> " = pu "];
(* Upper areole distribution gs *)
ToExpression["pl" <> ToString[Evaluate[State]] <> " = pl "];
(* Lower areole distribution gs *)
ToExpression["pT" <> ToString[Evaluate[State]] <> " = pT "];
(* Total areole distribution added in parallel gs
 for water loss CO2 gain  and not for inert gas transit *)
ToExpression["pvpd" <> ToString[Evaluate[State]] <> " = pvpd "];
ToExpression["pTk" <> ToString[Evaluate[State]] <> " = pTk "];
```

#### Accumulate Data

*In[•]:=*

```
ToExpression["gmd" <> ToString[Evaluate[State]] <> " = gmd "];
ToExpression["γtd" <> ToString[Evaluate[State]] <> " = γtd "];
ToExpression["Ogias" <> ToString[Evaluate[State]] <> " = Ogias "];
ToExpression["Ogiasc" <> ToString[Evaluate[State]] <> " = Ogiasc "];
ToExpression["OgiascErr" <> ToString[Evaluate[State]] <> " = OgiascErr "];
ToExpression["Odci" <> ToString[Evaluate[State]] <> " = Odci "];
ToExpression["gst" <> ToString[Evaluate[State]] <> " = gst "];
ToExpression["AkGT" <> ToString[Evaluate[State]] <> " = AkGT "];
ToExpression["Egs" <> ToString[Evaluate[State]] <> " = Egs "];
ToExpression["LFA" <> ToString[Evaluate[State]] <> " = LFA "];
ToExpression["LFAErr" <> ToString[Evaluate[State]] <> " = LFAErr "];
ToExpression["ciAvgRefErr" <> ToString[Evaluate[State]] <> " = ciAvgRefErr "];
ToExpression["ciAvgCorErr" <> ToString[Evaluate[State]] <> " = ciAvgCorErr "];
ToExpression["ciUErr" <> ToString[Evaluate[State]] <> " = ciUErr "];
ToExpression["ciLErr" <> ToString[Evaluate[State]] <> " = ciLErr "];
ToExpression["ciUCorErr" <> ToString[Evaluate[State]] <> " = ciUCorErr "];
ToExpression["gsuErr" <> ToString[Evaluate[State]] <> " = gsuErr "];
ToExpression["gsuCorErr" <> ToString[Evaluate[State]] <> " = gsuCorErr "];
ToExpression["NRMSEU" <> ToString[Evaluate[State]] <> " = NRMSEU "];
ToExpression["NRMSEL" <> ToString[Evaluate[State]] <> " = NRMSEL "];
ToExpression["RMSEU" <> ToString[Evaluate[State]] <> " = RMSEU "];
ToExpression["RMSEL" <> ToString[Evaluate[State]] <> " = RMSEL "];
ToExpression["NOdci" <> ToString[Evaluate[State]] <> " = NOdci "];
ToExpression["OgmErr" <> ToString[Evaluate[State]] <> " = OgmErr "];
ToExpression["OgmRefErr" <> ToString[Evaluate[State]] <> " = OgmRefErr "];
ToExpression["OgmCorErr" <> ToString[Evaluate[State]] <> " = OgmCorErr"];
ToExpression["MgmkErr" <> ToString[Evaluate[State]] <> " = MgmkErr "];
ToExpression["MgiasckErr" <> ToString[Evaluate[State]] <> " = MgiasckErr"];
ToExpression["gsET" <> ToString[Evaluate[State]] <> " = gsET "];
ToExpression["VPDM" <> ToString[Evaluate[State]] <> " = VPDM "];
ToExpression["gsETErr" <> ToString[Evaluate[State]] <> " = gsETErr"];
ToExpression["gsErr" <> ToString[Evaluate[State]] <> " = gsErr"];
```

### 3. Create bimodal distribution of stomatal conductances as function of instances on y axis

#### Specify upper and lower gs distributions (normalized to leaf area), alignment (1,0), and # of areoles for discretization (Anum)

*In[•]:=*

```
State = 3;
align = alignlist〚State〛;
(* set alighment to 1 for upper low matched to lower low gs,
or 0 for upper low matched to lower high gs *)
(* number of areoles *)
```

*In[•]:=*

```
ToExpression["γu=" <> "Dsu" <> ToString[Evaluate[State]]]
```

*Out[•]=*

$$1.32981\, e^{-22.2222\,(-0.8+x)^2} + 1.32981\, e^{-22.2222\,(-0.4+x)^2}$$

*In[•]:=*

```
ToExpression["γl=" <> "Dsl" <> ToString[Evaluate[State]]]
```

*Out[•]=*

$$1.32981\, e^{-22.2222\,(-0.8+x)^2} + 1.32981\, e^{-22.2222\,(-0.4+x)^2}$$

#### Find normalization condition: Laisk eq 4 such that y axis is proportion of all stomata/leaf area characterized by that conductance value given by the x axis

*In[•]:=*

$$\text{norm} = \text{Re}\left[\int_0^{\infty} \gamma u \, dx\right]$$

*Out[•]=*

0.998085

*In[•]:=*

```
γun = γu / norm
```

*Out[•]=*

$$1.00192 \left(1.32981\, e^{-22.2222\,(-0.8+x)^2} + 1.32981\, e^{-22.2222\,(-0.4+x)^2}\right)$$

*In[•]:=*

$$\text{Re}\left[\int_0^{\infty} \gamma un \, dx\right]$$

*Out[•]=*

1.

```
In[•]:= p = Plot[γun, {x, 0, xrange}, PlotRange → All, PlotStyle → {clist〚State〛, Thick}]
Out[•]=
```

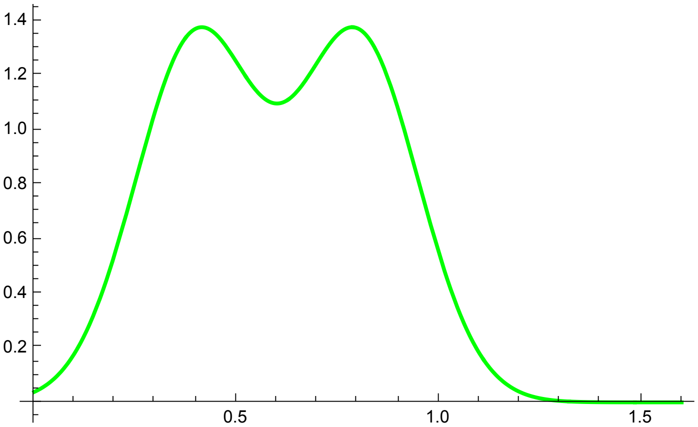


##### What is the mean values of this distribution of conductances?

*In[•]:=* $\text{gsu} = \text{Re}\left[\int_0^\infty \gamma\text{un}\, x \, dx\right]$

*Out[•]=*

0.60124

#### Total Conductance two sides plus $\gamma$m (inert gas experiment): find apparent gias from inert gas experiment

##### Try to discretize gs; first find the bounding gs values from low to high that describe equal fractions of leaf area

```
In[•]:= Clear[y]

In[•]:= gint = Table[0, Anum];

In[•]:= areole = Table[0, Anum];
```

*In[•]:=* $\text{Do}\Big[\text{sol} = \text{NSolve}\left[\int_0^y \gamma\text{un}\, dx == i / \text{Anum}, y, \text{Reals}\right];$

```
  areole〚i〛 = i / Anum - (i - 1) / Anum;
  y = y /. sol;
  gint〚i〛 = y〚1〛;
  Clear[y], {i, 1, Anum - 1}]
```

*In[•]:=* $\text{SolL} = \text{NSolve}\left[\int_0^y \gamma\text{un}\, dx == .99999, y, \text{Reals}\right]$

*Out[•]=*

```
{{y → 1.41619}}
```

*In[•]:=* **yL = y /. SolL**

*Out[•]=* {1.41619}

*In[•]:=* **gint⟦Anum⟧ = yL⟦1⟧**

*Out[•]=* 1.41619

##### Find the average value of gs for each of these intervals

*In[•]:=* **gdisc = Table[0, Length[gint]];**

*In[•]:=* $\text{gdisc}[\![1]\!] = \text{Re}\left[\int_0^{\text{gint}[\![1]\!]} \gamma\text{un}\; x \, dx\right]$

*Out[•]=* 0.000643379

*In[•]:=* $\text{Do}\left[\text{gdisc}[\![i]\!] = \text{Re}\left[\int_{\text{gint}[\![i-1]\!]}^{\text{gint}[\![i]\!]} \gamma\text{un}\; x \, dx\right], \{i, 2, \text{Anum}\}\right]$

##### gdisc are the average conductances for each equal area patch of areole (1/L): sum them up to find the global average (equal weights add to 1)

*In[•]:=* $\sum_{i=1}^{\text{Anum}} \text{gdisc}[\![i]\!]$

*Out[•]=* 0.601226

---

#### Lower surface

##### Find normalization condition: Laisk eq 4 such that y axis is proportion of all stomata/leaf area characterized by that conductance value given by the x axis

*In[•]:=* $\text{norm} = \text{Re}\left[\int_0^{\infty} \gamma\text{l} \, dx\right]$

*Out[•]=* 0.998085

*In[•]:=* $\gamma\text{ln} = \gamma\text{l} / \text{norm}$

*Out[•]=* $1.00192 \left(1.32981\, e^{-22.2222\,(-0.8+x)^2} + 1.32981\, e^{-22.2222\,(-0.4+x)^2}\right)$

*In[•]:=* $\text{Re}\left[\int_0^{\infty} \gamma\text{ln}\, dx\right]$

*Out[•]=*

```
1.
```

*In[•]:=*

```
pd = Plot[-γln, {x, 0, xrange}, PlotStyle → {clist〚State〛, Thick}, PlotRange → All]
```

*Out[•]=*

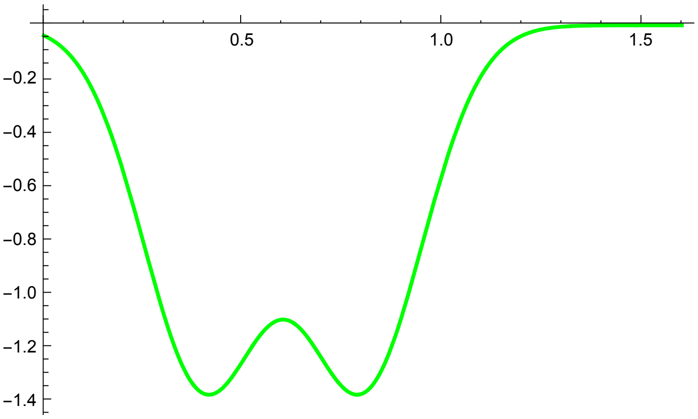


#### What is the mean values of this distribution of conductances?

*In[•]:=* $\text{gsl} = \text{Re}\left[\int_0^{\infty} \gamma\text{ln}\, x\, dx\right]$

*Out[•]=*

```
0.60124
```

#### Try to discretize gs; first find the bounding gs values from low to high that describe equal fractions of leaf area

*In[•]:=*

```
Clear[y]
```

*In[•]:=*

```
gintl = Table[0, Anum];
```

*In[•]:=*

```
areole = Table[0, Anum];
```

*In[•]:=* $\text{Do}\Big[\text{sol} = \text{NSolve}\left[\int_0^{y} \gamma\text{ln}\, dx == i / \text{Anum}, y, \text{Reals}\right];$

```
 areole〚i〛 = i / Anum - (i - 1) / Anum;
 y = y /. sol;
 gintl〚i〛 = y〚1〛;
 Clear[y], {i, 1, Anum - 1}]
```

*In[•]:=* $\text{SolL} = \text{NSolve}\left[\int_0^{y} \gamma\text{ln}\, dx == .99999, y, \text{Reals}\right]$

*Out[•]=*

```
{{y → 1.41619}}
```

*In[•]:=* **yL = y /. SolL**

*Out[•]=*

{1.41619}

*In[•]:=* **gintl⟦Anum⟧ = yL⟦1⟧**

*Out[•]=*

1.41619

```
In[•]:= AvkMcc = 10^6 Av /. cc → cckM /. cu → calist〚8〛; (* areole scale Farquhar model *)
```

##### Find totals at leaf level for different representations of total A

*In[•]:=*

```
10^6 Total[Aksol] / Anum (* Areole  solutions for Ak *)
```

*Out[•]=*

```
24.2664
```

*In[•]:=*

```
10^6 Total[Aktot] (* Sum upper and lower CO2 fluxes for each areole *)
```

*Out[•]=*

```
24.2664
```

*In[•]:=*

```
Total[AvkMcc] / Anum
 (* Areole scale Farquahr model mean, should be exactly Aktot *)
```

*Out[•]=*

```
24.2664
```

*In[•]:=*

```
10^6 Av /. cc → Total[cckM] / Anum
   (* Farquhar model inverted at leaf scale based on average areole mean ci *)
```

*Out[•]=*

```
24.3032
```

##### Check upper and lower individual areole fluxes of CO2: ‘LFA’ is total absolute fluxes from lower surface as index of how out of EQ ind areoles are.

*In[•]:=*

```
AUksol = Table[0, Anum];
ALksol = Table[0, Anum];
Do[AUksol〚i〛 = gdisc〚i〛/1.6 (cu - ciUk〚i〛) /. cu → calist〚8〛, {i, 1, Anum}];
Do[ALksol〚i〛 = gdiscl〚i〛/1.6 (clow - ciLk〚i〛), {i, 1, Anum}];
AUksol 10^6 Anum;
ALksol 10^6 Anum;
(AUksol + ALksol) 10^6 Anum;
Total[ALksol] (* Expected value zero *)
LFA = Total[Abs[ALksol]] 10^6
```

*Out[•]=*

$9.74088 \times 10^{-21}$

*Out[•]=*

```
3.35575
```

*In[•]:=*

```
LFAErr = 100 LFA / (Total[(AUksol + ALksol)] 10^6 )
```

*Out[•]=*

```
13.8288
```

#### Energy balance at areole scale: simple balance of dominant terms: absorbed radiation, sensible and latent heat: $RN=H+\lambda E$. As the areole heats up, driving

force increases but so does H, leading to inhomogenous Ek.

This is for amphi leaf with same external mole fraction of water vapor on both sides, so just add upper and lower surface areole conductances in parallel and double BL conductance.

```
In[•]:= ETk = Table[0, Anum];

In[•]:= ETUk = Table[0, Anum];
        ETLk = Table[0, Anum];

In[•]:= dXk = Table[0, Anum];
        VPDk = Table[0, Anum];
        Tk = Table[0, Anum];
        RNk = Table[RN, Anum]; (* solving energy balance on leaf area basis *)

In[•]:= H = Table[0, Anum];

In[•]:= Do[Tk〚i〛 = Tl /. FindRoot[RNk〚i〛 ==
              λ ((((1 / (Anum gdisc〚i〛) + δ / cD) ^ -1) + (1 / (Anum gdiscl〚i〛) + δ / cD) ^ -1))
                 (χ[1, Tl] - χa) + 2 kvh / δ (Tl - Ta),
             {Tl, Ta}, MaxIterations → 200], {i, 1, Anum}]

In[•]:= Do[dXk〚i〛 = (χ[1, Tk〚i〛] - χa), {i, 1, Anum}];

In[•]:= Do[ETk〚i〛 =
          dXk〚i〛 ((((1 / (Anum gdisc〚i〛) + δ / cD) ^ -1) + (1 / (Anum gdiscl〚i〛) + δ / cD) ^ -1)), {i,
          1, Anum}]

In[•]:= Do[ETUk〚i〛 = dXk〚i〛 ((1 / (Anum gdisc〚i〛) + δ / cD) ^ -1), {i, 1, Anum}]

In[•]:= Do[ETLk〚i〛 = dXk〚i〛 ((1 / (Anum gdiscl〚i〛) + δ / cD) ^ -1), {i, 1, Anum}]

In[•]:= Do[H〚i〛 = 2 kvh / δ (Tk〚i〛 - Ta), {i, 1, Anum}]

In[•]:= Do[VPDk〚i〛 = dXk〚i〛 Patm 10 ^ -3, {i, 1, Anum}]
```

In[•]:= $dXM = (1 / Anum) \sum_{i=1}^{Anum} dXk〚i〛$

Out[•]=

0.00846183

In[•]:= $VPDM = (1 / Anum) \sum_{i=1}^{Anum} VPDk〚i〛$

Out[•]=

0.857183

#### Find effective upper surface GX gs from upper mean E and mean driving force dX; compare to gsu

*In[•]:=*

$$\mathbf{ETM = (1 / Anum) \sum_{i=1}^{Anum} ETUk[\![i]\!]}$$

*Out[•]=*

0.00357931

*In[•]:=*

$$\mathbf{gsET = \left(\frac{dXM}{ETM} - \frac{\delta}{cD}\right) \wedge -1}$$

*Out[•]=*

0.536454

*In[•]:=* **gsu – gsET**

*Out[•]=*

0.064772

#### Find effective lower surface GX gs from upper mean E and mean driving force dX; compare to gsl

*In[•]:=*

$$\mathbf{ETLM = (1 / Anum) \sum_{i=1}^{Anum} ETLk[\![i]\!]}$$

*Out[•]=*

0.00357931

*In[•]:=*

$$\mathbf{gslET = \left(\frac{dXM}{ETLM} - \frac{\delta}{cD}\right) \wedge -1}$$

*Out[•]=*

0.536454

*In[•]:=* **gsl – gslET**

*Out[•]=*

0.064772

##### EB plots of VPD and Temperature across areoles

*In[•]:=*

```
pvpd = ListPlot[VPDk,  PlotStyle → clist〚State〛]
```

*Out[•]=*

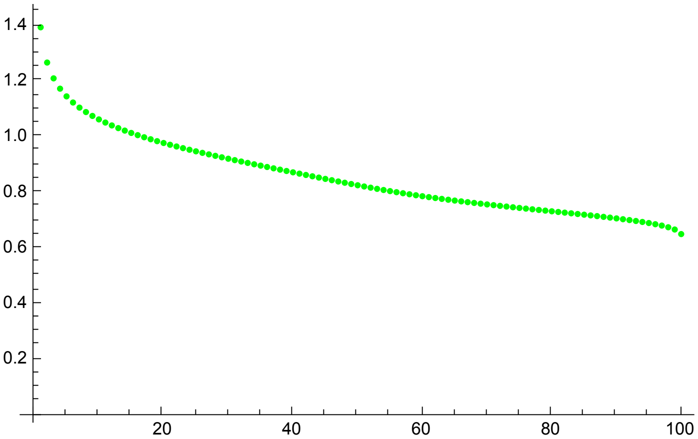


*In[•]:=*

```
pTk = ListPlot[Tk - 273.15, PlotStyle → clist〚State〛]
```

*Out[•]=*

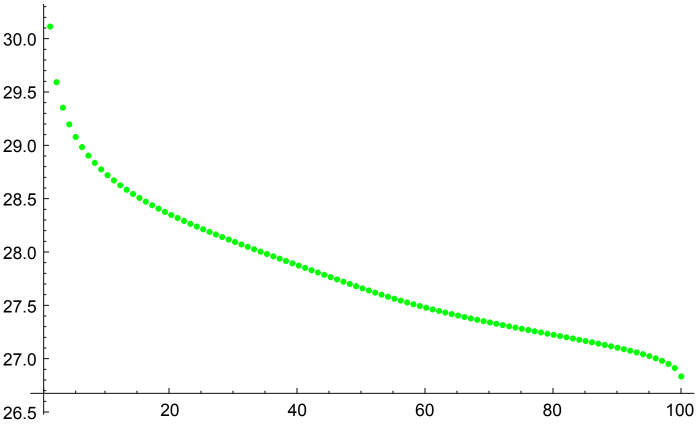


---

### Find Ohmic Equivalent terms as observed by gas exchange, or as corrected by giascref  from prior experiment (O_Ref) or giascRef and walked up from CiL==CL (O_Cor).

### Note that nice to show that 1D average Ohmic framework holds for calculations that involve avg c co2

#### concentrations, homogenous conductances (giasc, gm) even if A non-homogenous?

#### That is, if ciu=cu-A/gsu is broken and ciu not equal to mean areole ciu Mciuk, does Mciavg=Mciuk-AkGT/3 giasc? Or, does InvFM(MAk)=Mcck=Mciuk-MAk(1/(3 giasc)+1/gm)? In Words: Does inverse model of mean A give a cc equal to the mean cc across all areoles, and is this equal to the mean ciu across all areoles expected from the drop in Co2 from mean A and true gias,c and gm?

*In[•]:=*

```
AkGT = Total[Aktot];
(* Gas ex measures total CO2 flux into leaf: for some experiments lower
   is net zero aso thia represents total CO2 into upper surface *)
```

##### Ohmic model ci,u based on observed upper surface GX inferences (AkGT, gsET)

*In[•]:=*

```
Ocui = cu - 1.6 AkGT / gsET /. cu → calist〚8〛
```

*Out[•]=*

```
0.000327624
```

##### Ohmic ci,l based on zero lower net flux

*In[•]:=*

```
Ocli = clow ;(* Ohmic lower ci*)
```

##### Delta ci from Ohmic models

*In[•]:=*

```
Odci = Ocui - Ocli; (*Ohmic delta ci through leaf*)
```

##### Find Ohmic gias in water units from Parkhurst model of ci with uptake from one surface

*In[•]:=*

```
ORiasc = 2 Odci / AkGT (* Ohmic IAS Res to co2 based on Parkhurst idea that for
    homogeneous uptake through thickness avg co2 mol travels half distance *)
```

*Out[•]=*

```
0.0932973
```

```
In[•]:= Ogiasc = 1 / ORiasc (* compare to giasc *)
Out[•]=
        10.7184

In[•]:= ORias = ORiasc / 1.6 (* Ohmic IAS Res to H2O*)
Out[•]=
        0.0583108

In[•]:= Ogias = 1 / ORias (* Ohmic gias for water, compare to gias *)
Out[•]=
        17.1495

In[•]:= Oavgci = Ocui – AkGT / (3 Ogiasc)
Out[•]=
        0.000326869
```

#### Ohmic average ci and cui computed using ‘true’ reference giasc

#### State 1 only: Set giascref value to current giasc

```
In[•]:= OgiascRef = If[State == 1, Ogiasc, OgiascRef] (* Set ref value for remaining sims *)
Out[•]=
        2.1664

In[•]:= OcuiCor = clow + AkGT / (2 OgiascRef)
            (* Ohmic upper ci 'corrected' for unsat with reference state Ogiasc *)
Out[•]=
        0.000332093

In[•]:= OavgciRef = Ocui – AkGT / (3 OgiascRef)
            (* Ohmic avg ci using a giascref measured in first state and assumed
              constant – but if mde this correction would also correct cui, as below *)
Out[•]=
        0.00032389

In[•]:= OavgciCor = OcuiCor – AkGT / (3 OgiascRef)
            (* Ohmic avg ci 'corrected' for unsat with reference state giasc *)
Out[•]=
        0.000328359
```

### Areole (true) ci measures and aggregates (mean across areoles ))

```
In[•]:= ciukM = Total[ciUk] / Anum;

In[•]:= cilkM = Total[ciLk] / Anum;

In[•]:= McckM = Total[cckM] / Anum ; (* mean of cc's across areoles *)

In[•]:= McikM = Total[cikM] / Anum; (* mean of average ci's across areoles *)
```

```
In[•]:= dcikM = Total[dcik] / Anum; (* average dci across all areoles *)

In[•]:= Mgmk = AkGT / (McikM - McckM)
Out[•]=
        0.2

In[•]:= Mgiasck = AkGT / (3 (ciukM - McikM))
Out[•]=
        1.57031

In[•]:= MgmkErr = (gm - Mgmk) / gm;
        MgiasckErr = (giasc - Mgiasck) / giasc;
```

#### Inverse modeling of Ohmic avg ci, ciu, cc from true FM fed A averaged across leaf surface and true gm, giasc compared to areole mean quantities:<br>Expected to hold for all sims (Check) as products of areole specific properties with constants (gm, giasc) should be well-behaved.

```
In[•]:= MccAv = cc /. FindRoot[AkGT == Av, {cc, McckM}]
Out[•]=
        0.00020014

In[•]:= MciAv = MccAv + AkGT / gm
Out[•]=
        0.000321472

In[•]:= MciAVErr = 100 (McikM - MciAv) / McikM
Out[•]=
        0.0996823

In[•]:= MciuAv = MciAv + AkGT / (3 giasc)
Out[•]=
        0.000326623

In[•]:= MciuAvErr = 100 (ciukM - MciuAv) / ciukM
Out[•]=
        0.0981118
```

#### Ohmic gm inference based on current observed gias,c AkGT and inverted FM to get Ohmic cc (MccAv)

```
In[•]:= Ogm = AkGT / (Oavgci - MccAv) (* Allows giasc to change in reponse to info about
            dci from zero net lower flux and so absorb error: expect compensates *)
Out[•]=
        0.191482
```

#### Ohmic gm from Ocui and gias,c corrected back to ref state

*In[•]:=*

```
OgmRef = AkGT / (OavgciRef - MccAv) (* using ref state from
    first run should lead to large errors as distribution changes *)
```

*Out[•]=*

```
0.196091
```

#### Ohmic gm from cui walked up from cL and gias,c corrected back to ref state

*In[•]:=*

```
OgmCor = AkGT / (OavgciCor - MccAv)
```

*Out[•]=*

```
0.189257
```

#### Ohmic errors relative to true areole means: This comparison is valid if areole means behave well above

*In[•]:=*

```
ciAvgRefErr = 100 (MciAv - OavgciRef) / MciAv
    (* Percent error of average ci walked down from Ociu and ref giasc *)
```

*Out[•]=*

```
-0.752303
```

*In[•]:=*

```
ciAvgCorErr = 100 (MciAv - OavgciCor) / MciAv
    (* Percent error of average ci walked down from OciuCor and ref giasc *)
```

*Out[•]=*

```
-2.14236
```

*In[•]:=*

```
ciUErr =  100 (ciukM - Ocui) / ciukM
    (* Percent error of upper ci calculated gas ex vs true areole mean value *)
```

*Out[•]=*

```
-0.208092
```

*In[•]:=*

```
ciLErr = 100 (cilkM - Ocli) / cilkM
```

*Out[•]=*

```
-2.279
```

*In[•]:=*

```
ciUCorErr =
 100 (ciukM - OcuiCor) / ciukM (* Error in ciu walked up from clow with giascref *)
```

*Out[•]=*

```
-1.57488
```

```
In[•]:= gsuErr = 100 (gsu - (1.6 AkGT / (cu - MciuAv))) / gsu /.
          cu → calist〚8〛 (* Percent error in gsu relative to value that gives correct
            Fm expected value in OHmic calculation: gsu is true average for surface,
           but as it is variable at areole level and A is too so the ratio of the
            averages misbehaves. Suppressing as not sure makes sense to show? *)
Out[•]=
        11.9907

In[•]:= gsErr = 100 (gsET - gsu) / gsu (* Error in apparent gsET vs true gsu *)
Out[•]=
        -10.7733

In[•]:= gsuCorErr =
         100 (gsu - (1.6 AkGT / (cu - OcuiCor))) / gsu /. cu → calist〚8〛 (*error in inferenece
            of gsu based on correcting from lower surface with ref giasc *)
Out[•]=
        4.90177

In[•]:= NOdci = Odci / dcikM (* cui-clow relative to true mean areole dci *)
Out[•]=
        0.146506

In[•]:= OgmErr = 100 (gm - Ogm) / gm
Out[•]=
        4.25909

In[•]:= OgmRefErr = 100 (gm - OgmRef) / gm
Out[•]=
        1.95429

In[•]:= OgmCorErr = 100 (gm - OgmCor) / gm
Out[•]=
        5.37133

In[•]:= OgiascErr = 100 (giasc - Ogiasc) / giasc;
```

#### Plot A/ci results

```
In[•]:= fmcc = 10^-6 Table[10 i, {i, 1, 40}];

In[•]:= fmA = Av /. cc → fmcc;

In[•]:= fmAcc = Transpose[{fmcc, fmA}];
        fmAccP = ListPlot[fmAcc, PlotStyle → Black, Joined → True];
        (* True Farquhar model A/ci relation at areole scale *)

In[•]:= OciavgP = ListPlot[{{Oavgci, AkGT}}, PlotStyle → Purple]; (* find avg ci
         from PM and walking down from ciu using giasc from current state *)
```

```
In[•]:= OciavgPref = ListPlot[{{OavgciRef, AkGT}}, PlotStyle → Red];
        (* find avg ci from PM and walking down from ciu using
         a giascref from ref state and assuming does not change. *)

In[•]:= OavgciPCor = ListPlot[{{OavgciCor, AkGT}}, PlotStyle → Magenta];

In[•]:= OcuiCorP = ListPlot[{{OcuiCor, AkGT}}, PlotStyle → Orange];
        (* find ciu from PM and walking up from cil using giasc,ref from ref state. *)

In[•]:= OcuiP = ListPlot[{{Ocui, AkGT}}, PlotStyle → Blue]; (* gas x cui *)

In[•]:= McckMP = ListPlot[{{McckM, AkGT}}, PlotStyle → Green];
        (* Measured A vs actual mean areole average ci*)

In[•]:= MccAvP = ListPlot[{{MccAv, AkGT}}, PlotStyle → Black];
        (* Measured A vs FM Av inverse ci*)

In[•]:= Show[MccAvP, McckMP]
```

Out[•]=

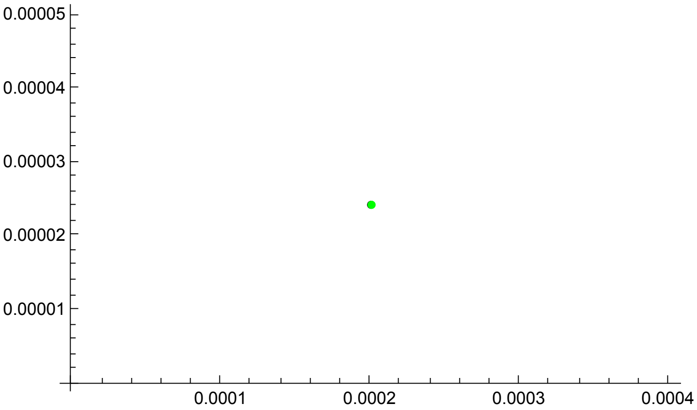


```
In[•]:= Show[fmAccP, OciavgP, OciavgPref, OcuiCorP, OcuiP, OavgciPCor, MccAvP]
```

Out[•]=

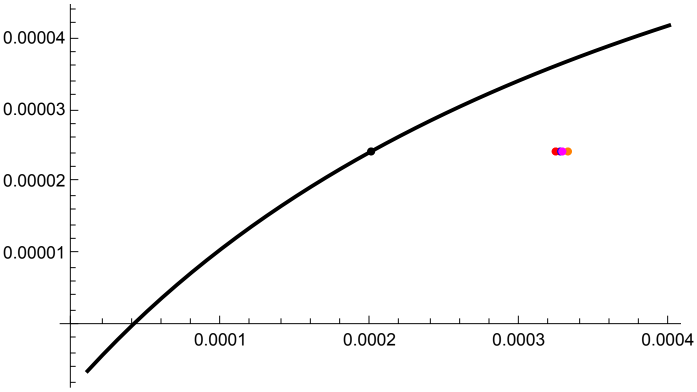

#### Scaled A/ci curves at areole scale: ‘acik’ is areole avg ci and A from solution so should follow FM; aciUk is ciU vs sum of upper and lower fluxes (should be equal to Aksol) but will show deviation from FM to extent lower fluxes non-zero.

```
In[•]:= Acik = Transpose[{10^6 cikM, 10^6 Aksol}];
        AciUk = Transpose[{10^6 ciUk, 10^6 Anum Aktot}];
        AUciUk = Transpose[{10^6 ciUk, 10^6 Anum AUksol}];

In[•]:= AcikP = ListPlot[Acik, PlotStyle → {Red, Thick}];

In[•]:= AciUkP = ListPlot[AciUk, PlotStyle → {Blue, Thick}];

In[•]:= AUciUkP = ListPlot[AUciUk, PlotStyle → {Magenta, Thick}];

In[•]:= scfmAci = Transpose[{10^6 fmcc, 10^6 fmA}];
        scfmAciP = ListPlot[scfmAci, PlotStyle → {Black, Thick}, Joined → True];
        (* True Farquhar model A/ci relation at areole scale *)

In[•]:= scOciavgPref = ListPlot[{{10^6 OavgciRef, 10^6 AkGT}},
           PlotStyle → Red, PlotMarkers → "OpenMarkers"]; (* find avg ci
         from PM and walking down from ciu using a giasc from ref state  *)

In[•]:= scOcuiP = ListPlot[{{10^6 Ocui, 10^6 AkGT}},
           PlotStyle → Blue, PlotMarkers → "OpenMarkers"]; (* gas x cui *)
```

*In[•]:=*

```
Show[scfmAciP, AUciUkP, AciUkP, AcikP, scOcuiP,
 scOciavgPref, PlotRange → All, AxesOrigin → {0, 0},
 AxesStyle → Directive[Black, 28], ImageSize → 600, AspectRatio → 1]
```

*Out[•]=*

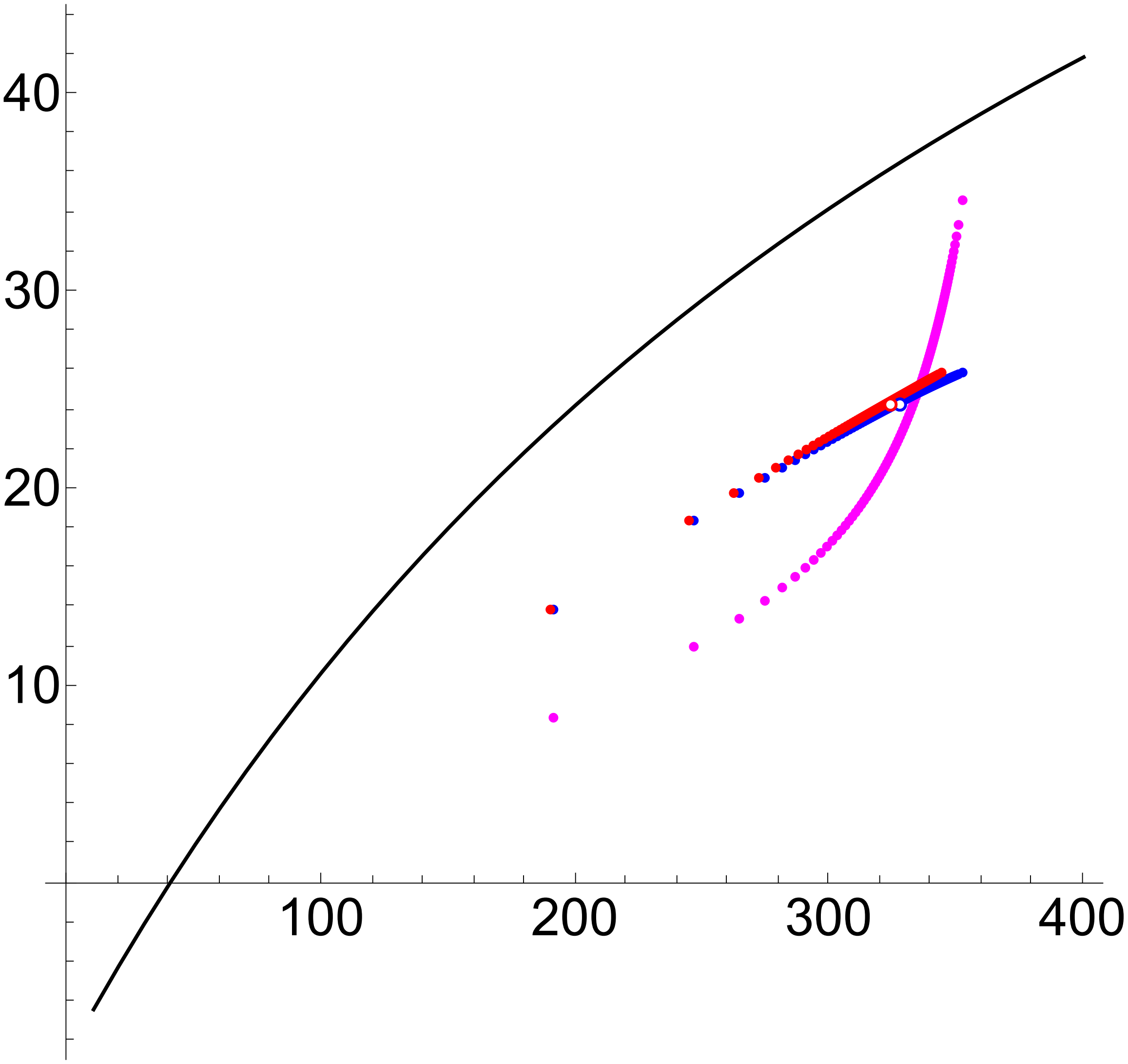


#### Build A Oci_avg curve from all solutions

*In[•]:=*

```
sol〚1〛;
```

*In[•]:=*

```
AllOcui = Table[0, Length[calist]];
AllOavgci = Table[0, Length[calist]];
AllAkGT = Table[0, Length[calist]];
```

*In[•]:=*

```
Do[ca = calist〚j〛;
 Aksol = Ak /. sol〚j〛 /. cu → calist〚j〛;
 fcsol = fc /. sol〚j〛 /. cu → calist〚j〛;
 ciUk = fcsol /. z → 0 /. cu → calist〚j〛;
 ciLk = fcsol /. z → L /. cu → calist〚j〛;
 clow = cl /. sol〚j〛 /. cu → calist〚j〛;
 AkGT = Total[Aksol] / Anum;
 Ocui = cu - 1.6 AkGT / gsET (* Ohmic upper ci*) /. cu → calist〚j〛;
 Oavgci = Ocui - AkGT / (3 Ogiasc);
 AllOcui〚j〛 = Ocui;
 AllOavgci〚j〛 = Oavgci;
 AllAkGT〚j〛 = AkGT;
 OAciu = Transpose[{AllOcui, AllAkGT}];
 OAciavg = Transpose[{AllOavgci, AllAkGT}], {j, 1, Length[calist]}]
```

*In[•]:=*

```
OAciavgP = ListPlot[OAciavg, PlotStyle → Red, Joined → True];
(* State 1 ref curve avg ci PM model and gasx cui *)
OAciuP = ListPlot[OAciu, PlotStyle → Blue, Joined → True];
(* State 1 ref curve gasx cui *)
```

Black line is Farquhar model and areole scale true relation, Red is gas ex A/ci based on Ohmic ci_avg using Ogiasc, Blue is Ohmic A/ciu.

*In[•]:=*

```
Show[OAciuP, fmAccP, OAciavgP, PlotRange → All]
```

*Out[•]=*

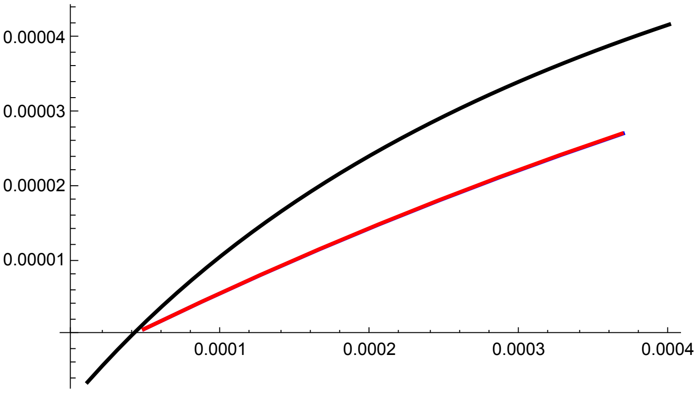


*In[•]:=*

```
Egs = gsu;
```

#### Accumulate Plots: avgciAciP and ciAciP are state 1 ref curves

*In[•]:=*

```
ToExpression["OAciavgP" <> ToString[Evaluate[State]] <> " = OAciavgP "];
(* Aci curve from state of choice RED *)
ToExpression["OAciuP" <> ToString[Evaluate[State]] <> " = OAciuP "];
(* Aciu curve from state of choice BLUE *)
ToExpression["fmAccP" <> ToString[Evaluate[State]] <> " = fmAccP "];
(* Aci curve Farquhar model for kth areole ci, BLACK *)
ToExpression["OciavgPref" <> ToString[Evaluate[State]] <> " = OciavgPref "];
(* Point data: A vs Ohmic(gas ex) avg ci calculated by Parkhurst
   model from Ocui and assuming giascref from state 1, RED *)
ToExpression["OciavgP" <> ToString[Evaluate[State]] <> " = OciavgP "];
(*Point data: A vs  Ohmic (gas ex) avg ci calculated
   by Parkhurst model all current state measurements, PURPLE *)
ToExpression["OavgciPCor" <> ToString[Evaluate[State]] <> " = OavgciPCor "];
(* Point data: A vs Ohmic(gas ex) avg ci calculated by Parkhurst
   model from OcuiCor and  giascref from state 1, MAGENTA *)
ToExpression["OcuiCorP" <> ToString[Evaluate[State]] <> " = OcuiCorP "]; (* Point
 data: A vs Ohmic (gas ex) upper  ci from giasc walking up from clow, Orange *)
ToExpression["OcuiP" <> ToString[Evaluate[State]] <> " = OcuiP "];
(*Point data: A vs  Ohmic (gas ex) upper  ci, BLUE *)
ToExpression["McckMP" <> ToString[Evaluate[State]] <> " = McckMP "];
(*Point data: A vs true mean areole avg ci, GREEN *)
ToExpression["MccAvP" <> ToString[Evaluate[State]] <> " = MccAvP "];
(*Point data: A vs FM Av inverse ci, BLACK *)
ToExpression["p" <> ToString[Evaluate[State]] <> " = p "];
(* Upper pdf distribution gs *)
ToExpression["pd" <> ToString[Evaluate[State]] <> " = pd "];
(* Lower pdf distribution gs *)
ToExpression["pu" <> ToString[Evaluate[State]] <> " = pu "];
(* Upper areole distribution gs *)
ToExpression["pl" <> ToString[Evaluate[State]] <> " = pl "];
(* Lower areole distribution gs *)
ToExpression["pT" <> ToString[Evaluate[State]] <> " = pT "];
(* Total areole distribution added in parallel gs
 for water loss CO2 gain  and not for inert gas transit *)
ToExpression["pvpd" <> ToString[Evaluate[State]] <> " = pvpd "];
ToExpression["pTk" <> ToString[Evaluate[State]] <> " = pTk "];
```

#### Accumulate Data

```
In[•]:= ToExpression["gmd" <> ToString[Evaluate[State]] <> " = gmd "];
ToExpression["γtd" <> ToString[Evaluate[State]] <> " = γtd "];
ToExpression["Ogias" <> ToString[Evaluate[State]] <> " = Ogias "];
ToExpression["Ogiasc" <> ToString[Evaluate[State]] <> " = Ogiasc "];
ToExpression["OgiascErr" <> ToString[Evaluate[State]] <> " = OgiascErr "];
ToExpression["Odci" <> ToString[Evaluate[State]] <> " = Odci "];
ToExpression["gst" <> ToString[Evaluate[State]] <> " = gst "];
ToExpression["AkGT" <> ToString[Evaluate[State]] <> " = AkGT "];
ToExpression["Egs" <> ToString[Evaluate[State]] <> " = Egs "];
ToExpression["LFA" <> ToString[Evaluate[State]] <> " = LFA "];
ToExpression["LFAErr" <> ToString[Evaluate[State]] <> " = LFAErr "];
ToExpression["ciAvgRefErr" <> ToString[Evaluate[State]] <> " = ciAvgRefErr "];
ToExpression["ciAvgCorErr" <> ToString[Evaluate[State]] <> " = ciAvgCorErr "];
ToExpression["ciUErr" <> ToString[Evaluate[State]] <> " = ciUErr "];
ToExpression["ciLErr" <> ToString[Evaluate[State]] <> " = ciLErr "];
ToExpression["ciUCorErr" <> ToString[Evaluate[State]] <> " = ciUCorErr "];
ToExpression["gsuErr" <> ToString[Evaluate[State]] <> " = gsuErr "];
ToExpression["gsuCorErr" <> ToString[Evaluate[State]] <> " = gsuCorErr "];
ToExpression["NRMSEU" <> ToString[Evaluate[State]] <> " = NRMSEU "];
ToExpression["NRMSEL" <> ToString[Evaluate[State]] <> " = NRMSEL "];
ToExpression["RMSEU" <> ToString[Evaluate[State]] <> " = RMSEU "];
ToExpression["RMSEL" <> ToString[Evaluate[State]] <> " = RMSEL "];
ToExpression["NOdci" <> ToString[Evaluate[State]] <> " = NOdci "];
ToExpression["OgmErr" <> ToString[Evaluate[State]] <> " = OgmErr "];
ToExpression["OgmRefErr" <> ToString[Evaluate[State]] <> " = OgmRefErr "];
ToExpression["OgmCorErr" <> ToString[Evaluate[State]] <> " = OgmCorErr"];
ToExpression["MgmkErr" <> ToString[Evaluate[State]] <> " = MgmkErr "];
ToExpression["MgiasckErr" <> ToString[Evaluate[State]] <> " = MgiasckErr"];
ToExpression["gsET" <> ToString[Evaluate[State]] <> " = gsET "];
ToExpression["VPDM" <> ToString[Evaluate[State]] <> " = VPDM "];
ToExpression["gsETErr" <> ToString[Evaluate[State]] <> " = gsETErr"];
ToExpression["gsErr" <> ToString[Evaluate[State]] <> " = gsErr"];
```

### 4. Create bimodal distribution of stomatal conductances as function of instances on y axis

#### Specify upper and lower gs distributions (normalized to leaf area), alignment (1,0), and # of areoles for discretization (Anum)

*In[•]:=*

```
State = 4;
align = alignlist〚State〛;
(* set alighment to 1 for upper low matched to lower low gs,
or 0 for upper low matched to lower high gs *)
(* number of areoles *)
```

*In[•]:=*

```
ToExpression["γu=" <> "Dsu" <> ToString[Evaluate[State]]]
```

*Out[•]=*

$$1.32981\, e^{-22.2222\,(-0.9+x)^2} + 1.99471\, e^{-50.\,(-0.3+x)^2}$$

*In[•]:=*

```
ToExpression["γl=" <> "Dsl" <> ToString[Evaluate[State]]]
```

*Out[•]=*

$$1.32981\, e^{-22.2222\,(-0.9+x)^2} + 1.99471\, e^{-50.\,(-0.3+x)^2}$$

#### Find normalization condition: Laisk eq 4 such that y axis is proportion of all stomata/leaf area characterized by that conductance value given by the x axis

*In[•]:=*

$$\text{norm} = \text{Re}\left[\int_0^{\infty} \gamma u \, dx\right]$$

*Out[•]=*

0.999325

*In[•]:=*

```
γun = γu / norm
```

*Out[•]=*

$$1.00068 \left(1.32981\, e^{-22.2222\,(-0.9+x)^2} + 1.99471\, e^{-50.\,(-0.3+x)^2}\right)$$

*In[•]:=*

$$\text{Re}\left[\int_0^{\infty} \gamma un \, dx\right]$$

*Out[•]=*

1.

```
In[•]:= p = Plot[γun, {x, 0, xrange}, PlotRange → All, PlotStyle → {clist〚State〛, Thick}]
```

Out[•]=

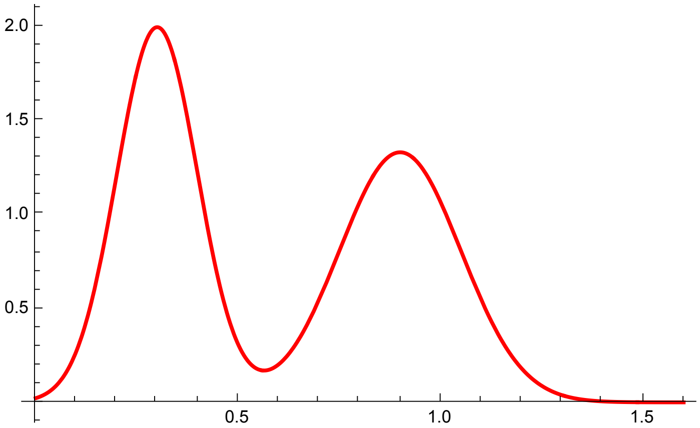


##### What is the mean values of this distribution of conductances?

In[•]:= $\text{gsu} = \text{Re}\left[\int_0^{\infty} \gamma\text{un}\; x\, dx\right]$

Out[•]=

```
0.600424
```

#### Total Conductance two sides plus $\gamma$m (inert gas experiment): find apparent gias from inert gas experiment

##### Try to discretize gs; first find the bounding gs values from low to high that describe equal fractions of leaf area

```
In[•]:= Clear[y]
```

```
In[•]:= gint = Table[0, Anum];
```

```
In[•]:= areole = Table[0, Anum];
```

In[•]:= $\text{Do}\Big[\text{sol} = \text{NSolve}\left[\int_0^{y} \gamma\text{un}\, dx == i / \text{Anum},\ y,\ \text{Reals}\right];$

```
areole〚i〛 = i / Anum - (i - 1) / Anum;
y = y /. sol;
gint〚i〛 = y〚1〛;
Clear[y], {i, 1, Anum - 1}]
```

In[•]:= $\text{SolL} = \text{NSolve}\left[\int_0^{y} \gamma\text{un}\, dx == .99999,\ y,\ \text{Reals}\right]$

Out[•]=

```
{{y → 1.51615}}
```

*In[•]:=*

```
yL = y /. SolL
```

*Out[•]=*

```
{1.51615}
```

*In[•]:=*

```
gint〚Anum〛 = yL〚1〛
```

*Out[•]=*

```
1.51615
```

##### Find the average value of gs for each of these intervals

*In[•]:=*

```
gdisc = Table[0, Length[gint]];
```

*In[•]:=*

$$\text{gdisc}[\![1]\!] = \text{Re}\left[\int_0^{\text{gint}[\![1]\!]} \gamma\text{un}\; x \; dx\right]$$

*Out[•]=*

```
0.000662781
```

*In[•]:=*

$$\text{Do}\left[\text{gdisc}[\![i]\!] = \text{Re}\left[\int_{\text{gint}[\![i-1]\!]}^{\text{gint}[\![i]\!]} \gamma\text{un}\; x \; dx\right], \{i, 2, \text{Anum}\}\right]$$

##### gdisc are the average conductances for each equal area patch of areole (1/L): sum them up to find the global average (equal weights add to 1)

*In[•]:=*

$$\sum_{i=1}^{\text{Anum}} \text{gdisc}[\![i]\!]$$

*Out[•]=*

```
0.600409
```

---

#### Lower surface

##### Find normalization condition: Laisk eq 4 such that y axis is proportion of all stomata/leaf area characterized by that conductance value given by the x axis

*In[•]:=*

$$\text{norm} = \text{Re}\left[\int_0^{\infty} \gamma\text{l} \; dx\right]$$

*Out[•]=*

```
0.999325
```

*In[•]:=*

$$\gamma\text{ln} = \gamma\text{l} / \text{norm}$$

*Out[•]=*

$$1.00068 \left(1.32981\, e^{-22.2222\,(-0.9+x)^2} + 1.99471\, e^{-50.\,(-0.3+x)^2}\right)$$

*In[•]:=* $\mathbf{Re}\left[\int_0^{\infty} \gamma ln \, dx\right]$

*Out[•]=*

1.

*In[•]:=*

```
pd = Plot[-γln, {x, 0, xrange}, PlotStyle → {clist〚State〛, Thick}, PlotRange → All]
```

*Out[•]=*

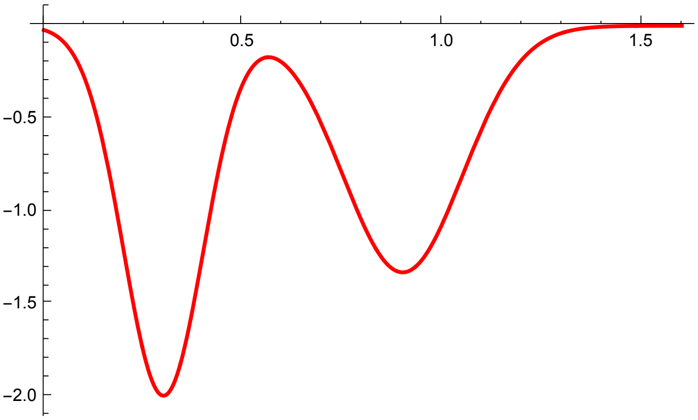


#### What is the mean values of this distribution of conductances?

*In[•]:=* $gsl = Re\left[\int_0^{\infty} \gamma ln \; x \, dx\right]$

*Out[•]=*

0.600424

#### Try to discretize gs; first find the bounding gs values from low to high that describe equal fractions of leaf area

*In[•]:=*

```
Clear[y]
```

*In[•]:=*

```
gintl = Table[0, Anum];
```

*In[•]:=*

```
areole = Table[0, Anum];
```

*In[•]:=* $Do\Big[sol = NSolve\left[\int_0^{y} \gamma ln \, dx == i / Anum, y, Reals\right];$

```
 areole〚i〛 = i / Anum - (i - 1) / Anum;
 y = y /. sol;
 gintl〚i〛 = y〚1〛;
 Clear[y], {i, 1, Anum - 1}]
```

*In[•]:=* $SolL = NSolve\left[\int_0^{y} \gamma ln \, dx == .99999, y, Reals\right]$

*Out[•]=*

{{y → 1.51615}}

*In[●]:=*

```
yL = y /. SolL
```

*Out[●]=*

```
{1.51615}
```

*In[●]:=*

```
gintl〚Anum〛 = yL〚1〛
```

*Out[●]=*

```
1.51615
```

#### Find the average value of gs for each of these intervals

*In[●]:=*

```
gdiscL = Table[0, Length[gint]];
```

*In[●]:=*

```
gdiscl = Table[0, Length[gint]];
```

*In[●]:=*

$$\text{gdiscL}[\![1]\!] = \text{Re}\left[\int_{0}^{\text{gintl}[\![1]\!]} \gamma\text{ln}\, x \, dx\right]$$

*Out[●]=*

```
0.000662781
```

*In[●]:=*

$$\text{Do}\left[\text{gdiscL}[\![i]\!] = \text{Re}\left[\int_{\text{gintl}[\![i-1]\!]}^{\text{gintl}[\![i]\!]} \gamma\text{ln}\, x \, dx\right], \{i, 2, \text{Anum}\}\right]$$

#### gdisc are the average conductances for each equal area patch of areole (1/L): sum them up to find the global average (equal weights add to 1)

*In[●]:=*

$$\sum_{i=1}^{\text{Anum}} \text{gdiscL}[\![i]\!]$$

*Out[●]=*

```
0.600409
```

#### Both gdisc gdiscL run low to high: To invert gdiscl for unaligned, or preserve order for aligned

*In[●]:=*

```
If[align ≠ 1, Do[gdiscl〚i + 1〛 = gdiscL〚Anum - i〛, {i, 0, Anum - 1}], gdiscl = gdiscL];
```

```
In[•]:= AvkMcc = 10^6 Av /. cc → cckM /. cu → calist〚8〛; (* areole scale Farquhar model *)
```

##### Find totals at leaf level for different representations of total A

*In[•]:=*

```
10^6 Total[Aksol] / Anum (* Areole  solutions for Ak *)
```

*Out[•]=*

```
23.9153
```

*In[•]:=*

```
10^6 Total[Aktot] (* Sum upper and lower CO2 fluxes for each areole *)
```

*Out[•]=*

```
23.9153
```

*In[•]:=*

```
Total[AvkMcc] / Anum
 (* Areole scale Farquahr model mean, should be exactly Aktot *)
```

*Out[•]=*

```
23.9153
```

*In[•]:=*

```
10^6 Av /. cc → Total[cckM] / Anum
   (* Farquhar model inverted at leaf scale based on average areole mean ci *)
```

*Out[•]=*

```
23.9687
```

##### Check upper and lower individual areole fluxes of CO2: ‘LFA’ is total absolute fluxes from lower surface as index of how out of EQ ind areoles are.

*In[•]:=*

```
AUksol = Table[0, Anum];
ALksol = Table[0, Anum];
Do[AUksol⟦i⟧ = gdisc⟦i⟧/1.6 (cu - ciUk⟦i⟧) /. cu → calist⟦8⟧, {i, 1, Anum}];
Do[ALksol⟦i⟧ = gdiscl⟦i⟧/1.6 (clow - ciLk⟦i⟧), {i, 1, Anum}];
AUksol 10^6 Anum;
ALksol 10^6 Anum;
(AUksol + ALksol) 10^6 Anum;
Total[ALksol] (* Expected value zero *)
LFA = Total[Abs[ALksol]] 10^6
```

*Out[•]=*

$3.81165 \times 10^{-21}$

*Out[•]=*

```
4.71838
```

*In[•]:=*

```
LFAErr = 100 LFA / (Total[(AUksol + ALksol)] 10^6 )
```

*Out[•]=*

```
19.7296
```

#### Energy balance at areole scale: simple balance of dominant terms: absorbed radiation, sensible and latent heat: RN=H+$\lambda$E. As the areole heats up, driving

force increases but so does H, leading to inhomogenous Ek.

This is for amphi leaf with same external mole fraction of water vapor on both sides, so just add upper and lower surface areole conductances in parallel and double BL conductance.

```
In[•]:= ETk = Table[0, Anum];

In[•]:= ETUk = Table[0, Anum];
        ETLk = Table[0, Anum];

In[•]:= dXk = Table[0, Anum];
        VPDk = Table[0, Anum];
        Tk = Table[0, Anum];
        RNk = Table[RN, Anum]; (* solving energy balance on leaf area basis *)

In[•]:= H = Table[0, Anum];

In[•]:= Do[Tk〚i〛 = Tl /. FindRoot[RNk〚i〛 ==
              λ ((((1 / (Anum gdisc〚i〛) + δ / cD)^-1) + (1 / (Anum gdiscl〚i〛) + δ / cD)^-1))
                 (χ[1, Tl] - χa) + 2 kvh / δ (Tl - Ta),
             {Tl, Ta}, MaxIterations → 200], {i, 1, Anum}]

In[•]:= Do[dXk〚i〛 = (χ[1, Tk〚i〛] - χa), {i, 1, Anum}];

In[•]:= Do[ETk〚i〛 =
          dXk〚i〛 ((((1 / (Anum gdisc〚i〛) + δ / cD)^-1) + (1 / (Anum gdiscl〚i〛) + δ / cD)^-1)), {i,
          1, Anum}]

In[•]:= Do[ETUk〚i〛 = dXk〚i〛 ((1 / (Anum gdisc〚i〛) + δ / cD)^-1), {i, 1, Anum}]

In[•]:= Do[ETLk〚i〛 = dXk〚i〛 ((1 / (Anum gdiscl〚i〛) + δ / cD)^-1), {i, 1, Anum}]

In[•]:= Do[H〚i〛 = 2 kvh / δ (Tk〚i〛 - Ta), {i, 1, Anum}]

In[•]:= Do[VPDk〚i〛 = dXk〚i〛 Patm 10^-3, {i, 1, Anum}]
```

In[•]:= $\text{dXM} = (1 / \text{Anum}) \sum_{i=1}^{\text{Anum}} \text{dXk}[\![i]\!]$

Out[•]=

0.00869742

In[•]:= $\text{VPDM} = (1 / \text{Anum}) \sum_{i=1}^{\text{Anum}} \text{VPDk}[\![i]\!]$

Out[•]=

0.881048

#### Find effective upper surface GX gs from upper mean E and mean driving force dX; compare to gsu

*In[•]:=* $$\mathbf{ETM = (1 / Anum) \sum_{i=1}^{Anum} ETUk[\![i]\!]}$$

*Out[•]=*

0.00345933

*In[•]:=* $$\mathbf{gsET = \left(\frac{dXM}{ETM} - \frac{\delta}{cD}\right) \wedge -1}$$

*Out[•]=*

0.496477

*In[•]:=* **gsu – gsET**

*Out[•]=*

0.103932

#### Find effective lower surface GX gs from upper mean E and mean driving force dX; compare to gsl

*In[•]:=* $$\mathbf{ETLM = (1 / Anum) \sum_{i=1}^{Anum} ETLk[\![i]\!]}$$

*Out[•]=*

0.00345933

*In[•]:=* $$\mathbf{gslET = \left(\frac{dXM}{ETLM} - \frac{\delta}{cD}\right) \wedge -1}$$

*Out[•]=*

0.496477

*In[•]:=* **gsl – gslET**

*Out[•]=*

0.103932

##### EB plots of VPD and Temperature across areoles

*In[•]:=*

```
pvpd = ListPlot[VPDk,  PlotStyle → clist〚State〛]
```

*Out[•]=*

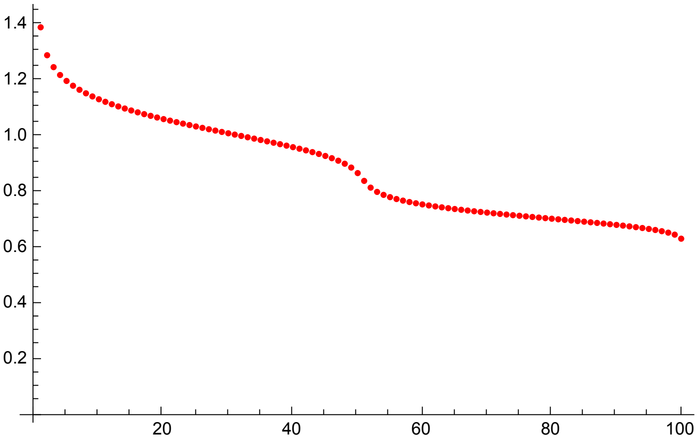


*In[•]:=*

```
pTk = ListPlot[Tk - 273.15, PlotStyle → clist〚State〛]
```

*Out[•]=*

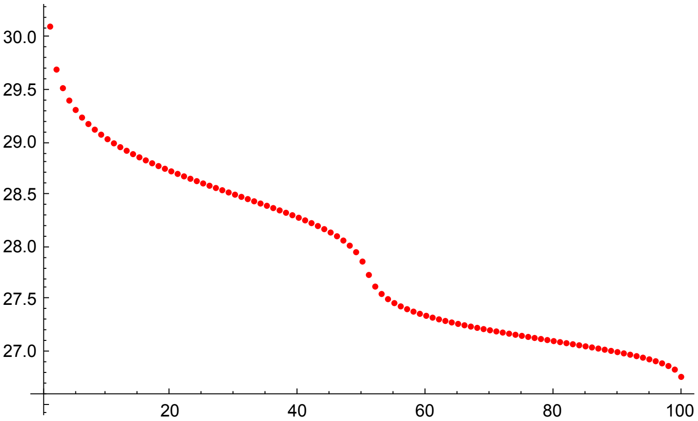


---

### Find Ohmic Equivalent terms as observed by gas exchange, or as corrected by giascref from prior experiment (O_Ref) or giascRef and walked up from CiL==CL (O_Cor).

### Note that nice to show that 1D average Ohmic framework holds for calculations that involve avg c co2

#### concentrations, homogenous conductances (giasc, gm) even if A non-homogenous?

#### That is, if ciu=cu-A/gsu is broken and ciu not equal to mean areole ciu Mciuk, does Mciavg=Mciuk-AkGT/3 giasc? Or, does InvFM(MAk)=Mcck=Mciuk-MAk(1/(3 giasc)+1/gm)? In Words: Does inverse model of mean A give a cc equal to the mean cc across all areoles, and is this equal to the mean ciu across all areoles expected from the drop in Co2 from mean A and true gias,c and gm?

```
In[•]:= AkGT = Total[Aktot];
        (* Gas ex measures total CO2 flux into leaf: for some experiments lower
           is net zero aso thia represents total CO2 into upper surface *)
```

##### Ohmic model ci,u based on observed upper surface GX inferences (AkGT, gsET)

```
In[•]:= Ocui = cu - 1.6 AkGT / gsET /. cu → calist〚8〛
Out[•]=
        0.000322928
```

##### Ohmic ci,l based on zero lower net flux

```
In[•]:= Ocli = clow ; (* Ohmic lower ci*)
```

##### Delta ci from Ohmic models

```
In[•]:= Odci = Ocui - Ocli; (*Ohmic delta ci through leaf*)
```

##### Find Ohmic gias in water units from Parkhurst model of ci with uptake from one surface

```
In[•]:= ORiasc = 2 Odci / AkGT (* Ohmic IAS Res to co2 based on Parkhurst idea that for
            homogeneous uptake through thickness avg co2 mol travels half distance *)
Out[•]=
        -0.307583
```

```
In[•]:= Ogiasc = 1 / ORiasc (* compare to giasc *)
Out[•]=
        -3.25116

In[•]:= ORias = ORiasc / 1.6 (* Ohmic IAS Res to H2O*)
Out[•]=
        -0.192239

In[•]:= Ogias = 1 / ORias (* Ohmic gias for water, compare to gias *)
Out[•]=
        -5.20185

In[•]:= Oavgci = Ocui - AkGT / (3 Ogiasc)
Out[•]=
        0.00032538
```

##### Ohmic average ci and cui computed using ‘true’ reference giasc

##### State 1 only: Set giascref value to current giasc

```
In[•]:= OgiascRef = If[State == 1, Ogiasc, OgiascRef] (* Set ref value for remaining sims *)
Out[•]=
        2.1664

In[•]:= OcuiCor = clow + AkGT / (2 OgiascRef)
            (* Ohmic upper ci 'corrected' for unsat with reference state Ogiasc *)
Out[•]=
        0.000332126

In[•]:= OavgciRef = Ocui - AkGT / (3 OgiascRef)
            (* Ohmic avg ci using a giascref measured in first state and assumed
              constant - but if mde this correction would also correct cui, as below *)
Out[•]=
        0.000319248

In[•]:= OavgciCor = OcuiCor - AkGT / (3 OgiascRef)
            (* Ohmic avg ci 'corrected' for unsat with reference state giasc *)
Out[•]=
        0.000328446
```

#### Areole (true) ci measures and aggregates (mean across areoles ))

```
In[•]:= ciukM = Total[ciUk] / Anum;

In[•]:= cilkM = Total[ciLk] / Anum;

In[•]:= McckM = Total[cckM] / Anum ; (* mean of cc's across areoles *)

In[•]:= McikM = Total[cikM] / Anum; (* mean of average ci's across areoles *)
```

```
In[•]:= dcikM = Total[dcik] / Anum; (* average dci across all areoles *)

In[•]:= Mgmk = AkGT / (McikM - McckM)
Out[•]=
        0.2

In[•]:= Mgiasck = AkGT / (3 (ciukM - McikM))
Out[•]=
        1.57031

In[•]:= MgmkErr = (gm - Mgmk) / gm;
        MgiasckErr = (giasc - Mgiasck) / giasc;
```

#### Inverse modeling of Ohmic avg ci, ciu, cc from true FM fed A averaged across leaf surface and true gm, giasc compared to areole mean quantities:<br>Expected to hold for all sims (Check) as products of areole specific properties with constants (gm, giasc) should be well-behaved.

```
In[•]:= MccAv = cc /. FindRoot[AkGT == Av, {cc, McckM}]
Out[•]=
        0.000197094

In[•]:= MciAv = MccAv + AkGT / gm
Out[•]=
        0.00031667

In[•]:= MciAVErr = 100 (McikM - MciAv) / McikM
Out[•]=
        0.145719

In[•]:= MciuAv = MciAv + AkGT / (3 giasc)
Out[•]=
        0.000321747

In[•]:= MciuAvErr = 100 (ciukM - MciuAv) / ciukM
Out[•]=
        0.143423
```

#### Ohmic gm inference based on current observed gias,c AkGT and inverted FM to get Ohmic cc (MccAv)

```
In[•]:= Ogm = AkGT / (Oavgci - MccAv) (* Allows giasc to change in reponse to info about
           dci from zero net lower flux and so absorb error: expect compensates *)
Out[•]=
        0.186421
```

#### Ohmic gm from Ocui and gias,c corrected back to ref state

```
In[•]:= OgmRef = AkGT / (OavgciRef – MccAv) (* using ref state from
            first run should lead to large errors as distribution changes *)
Out[•]=
        0.195779
```

#### Ohmic gm from cui walked up from cL and gias,c corrected back to ref state

```
In[•]:= OgmCor = AkGT / (OavgciCor – MccAv)
Out[•]=
        0.18207
```

#### Ohmic errors relative to true areole means: This comparison is valid if areole means behave well above

```
In[•]:= ciAvgRefErr = 100 (MciAv – OavgciRef) / MciAv
            (* Percent error of average ci walked down from Ociu and ref giasc *)
Out[•]=
        –0.814165

In[•]:= ciAvgCorErr = 100 (MciAv – OavgciCor) / MciAv
            (* Percent error of average ci walked down from OciuCor and ref giasc *)
Out[•]=
        –3.71862

In[•]:= ciUErr = 100 (ciukM – Ocui) / ciukM
            (* Percent error of upper ci calculated gas ex vs true areole mean value *)
Out[•]=
        –0.223233

In[•]:= ciLErr = 100 (cilkM – Ocli) / cilkM
Out[•]=
        –3.81827

In[•]:= ciUCorErr =
         100 (ciukM – OcuiCor) / ciukM (* Error in ciu walked up from clow with giascref *)
Out[•]=
        –3.07776
```

```
In[•]:= gsuErr = 100 (gsu - (1.6 AkGT / (cu - MciuAv))) / gsu /.
          cu → calist〚8〛 (* Percent error in gsu relative to value that gives correct
            Fm expected value in OHmic calculation: gsu is true average for surface,
           but as it is variable at areole level and A is too so the ratio of the
            averages misbehaves. Suppressing as not sure makes sense to show? *)
Out[•]=
        18.5586

In[•]:= gsErr = 100 (gsET - gsu) / gsu (* Error in apparent gsET vs true gsu *)
Out[•]=
        -17.3102

In[•]:= gsuCorErr =
         100 (gsu - (1.6 AkGT / (cu - OcuiCor))) / gsu /. cu → calist〚8〛 (*error in inferenece
            of gsu based on correcting from lower surface with ref giasc *)
Out[•]=
        6.10501

In[•]:= NOdci = Odci / dcikM (* cui-clow relative to true mean areole dci *)
Out[•]=
        -0.483001

In[•]:= OgmErr = 100 (gm - Ogm) / gm
Out[•]=
        6.78944

In[•]:= OgmRefErr = 100 (gm - OgmRef) / gm
Out[•]=
        2.11062

In[•]:= OgmCorErr = 100 (gm - OgmCor) / gm
Out[•]=
        8.96504

In[•]:= OgiascErr = 100 (giasc - Ogiasc) / giasc;
```

#### Plot A/ci results

```
In[•]:= fmcc = 10^-6 Table[10 i, {i, 1, 40}];

In[•]:= fmA = Av /. cc → fmcc;

In[•]:= fmAcc = Transpose[{fmcc, fmA}];
        fmAccP = ListPlot[fmAcc, PlotStyle → Black, Joined → True];
        (* True Farquhar model A/ci relation at areole scale *)

In[•]:= OciavgP = ListPlot[{{Oavgci, AkGT}}, PlotStyle → Purple]; (* find avg ci
         from PM and walking down from ciu using giasc from current state *)
```

```
In[•]:= OciavgPref = ListPlot[{{OavgciRef, AkGT}}, PlotStyle → Red];
        (* find avg ci from PM and walking down from ciu using
         a giascref from ref state and assuming does not change. *)

In[•]:= OavgciPCor = ListPlot[{{OavgciCor, AkGT}}, PlotStyle → Magenta];

In[•]:= OcuiCorP = ListPlot[{{OcuiCor, AkGT}}, PlotStyle → Orange];
        (* find ciu from PM and walking up from cil using giasc,ref from ref state. *)

In[•]:= OcuiP = ListPlot[{{Ocui, AkGT}}, PlotStyle → Blue]; (* gas x cui *)

In[•]:= McckMP = ListPlot[{{McckM, AkGT}}, PlotStyle → Green];
        (* Measured A vs actual mean areole average ci*)

In[•]:= MccAvP = ListPlot[{{MccAv, AkGT}}, PlotStyle → Black];
        (* Measured A vs FM Av inverse ci*)

In[•]:= Show[MccAvP, McckMP]
```

Out[•]=

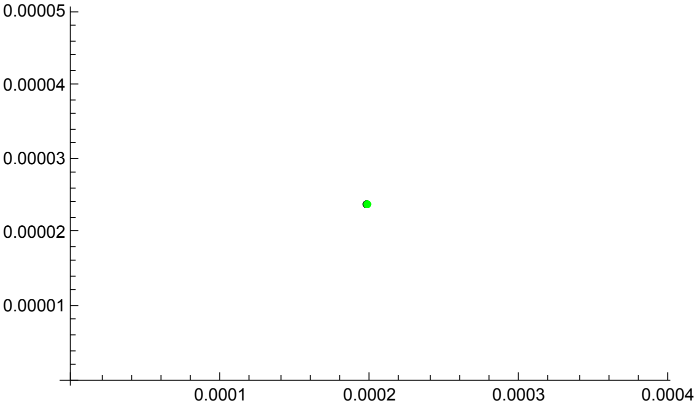


```
In[•]:= Show[fmAccP, OciavgP, OciavgPref, OcuiCorP, OcuiP, OavgciPCor, MccAvP]
```

Out[•]=

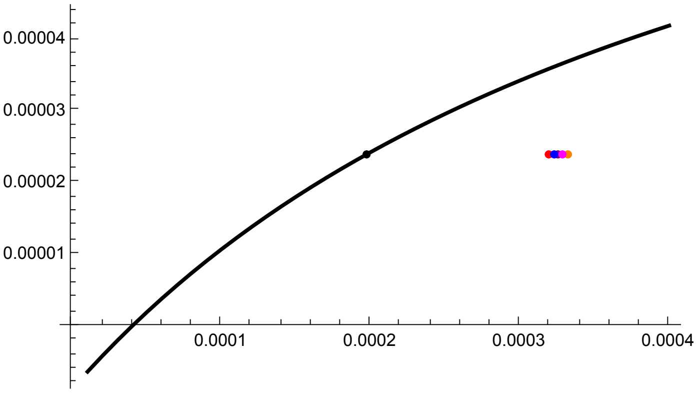

##### Scaled A/ci curves at areole scale: ‘acik’ is areole avg ci and A from solution so should follow FM; aciUk is ciU vs sum of upper and lower fluxes (should be equal to Aksol) but will show deviation from FM to extent lower fluxes non-zero.

```
In[•]:= Acik = Transpose[{10^6 cikM, 10^6 Aksol}];
        AciUk = Transpose[{10^6 ciUk, 10^6 Anum Aktot}];
        AUciUk = Transpose[{10^6 ciUk, 10^6 Anum AUksol}];

In[•]:= AcikP = ListPlot[Acik, PlotStyle → {Red, Thick}];

In[•]:= AciUkP = ListPlot[AciUk, PlotStyle → {Blue, Thick}];

In[•]:= AUciUkP = ListPlot[AUciUk,  PlotStyle → {Magenta, Thick}];

In[•]:= scfmAci = Transpose[{10^6 fmcc, 10^6 fmA}];
        scfmAciP = ListPlot[scfmAci, PlotStyle → {Black, Thick}, Joined → True];
        (* True Farquhar model A/ci relation at areole scale *)

In[•]:= scOciavgPref = ListPlot[{{10^6 OavgciRef, 10^6 AkGT}},
           PlotStyle → Red, PlotMarkers → "OpenMarkers"]; (* find avg ci
         from PM and walking down from ciu using a giasc from ref state  *)

In[•]:= scOcuiP = ListPlot[{{10^6 Ocui, 10^6 AkGT}},
           PlotStyle → Blue, PlotMarkers → "OpenMarkers"]; (* gas x cui *)
```

In[•]:=

```
Show[scfmAciP, AUciUkP, AciUkP, AcikP, scOcuiP,
 scOciavgPref, PlotRange → All, AxesOrigin → {0, 0},
 AxesStyle → Directive[Black, 28], ImageSize → 600, AspectRatio → 1]
```

Out[•]=

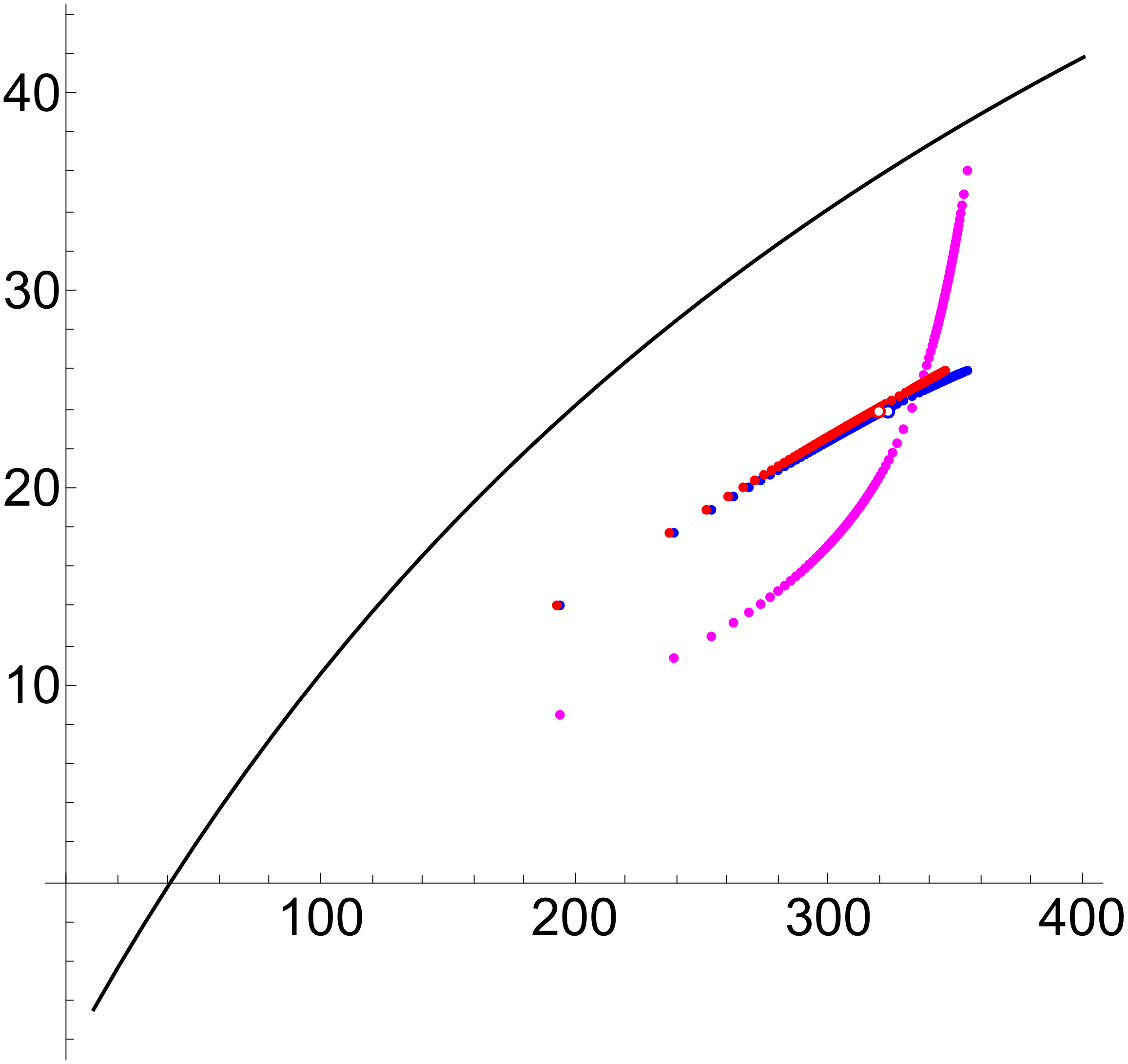


#### Build A Oci_avg curve from all solutions

In[•]:=

```
sol〚1〛;
```

In[•]:=

```
AllOcui = Table[0, Length[calist]];
AllOavgci = Table[0, Length[calist]];
AllAkGT = Table[0, Length[calist]];
```

*In[•]:=*

```
Do[ca = calist〚j〛;
 Aksol = Ak /. sol〚j〛 /. cu → calist〚j〛;
 fcsol = fc /. sol〚j〛 /. cu → calist〚j〛;
 ciUk = fcsol /. z → 0 /. cu → calist〚j〛;
 ciLk = fcsol /. z → L /. cu → calist〚j〛;
 clow = cl /. sol〚j〛 /. cu → calist〚j〛;
 AkGT = Total[Aksol] / Anum;
 Ocui = cu - 1.6 AkGT / gsET(* Ohmic upper ci*) /. cu → calist〚j〛;
 Oavgci = Ocui - AkGT / (3 Ogiasc);
 AllOcui〚j〛 = Ocui;
 AllOavgci〚j〛 = Oavgci;
 AllAkGT〚j〛 = AkGT;
 OAciu = Transpose[{AllOcui, AllAkGT}];
 OAciavg = Transpose[{AllOavgci, AllAkGT}], {j, 1, Length[calist]}]
```

*In[•]:=*

```
OAciavgP = ListPlot[OAciavg, PlotStyle → Red, Joined → True];
(* State 1 ref curve avg ci PM model and gasx cui *)
OAciuP = ListPlot[OAciu, PlotStyle → Blue, Joined → True];
(* State 1 ref curve gasx cui *)
```

#### Black line is Farquhar model and areole scale true relation, Red is gas ex A/ci based on Ohmic ci_avg using Ogiasc, Blue is Ohmic A/ciu.

*In[•]:=*

```
Show[OAciuP, fmAccP, OAciavgP, PlotRange → All]
```

*Out[•]=*

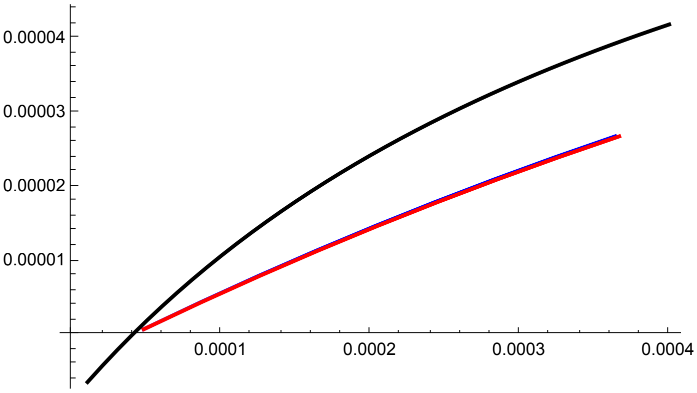


*In[•]:=*

```
Egs = gsu;
```

#### Accumulate Plots: avgciAciP and ciAciP are state 1 ref curves

In[•]:=

```
ToExpression["OAciavgP" <> ToString[Evaluate[State]] <> " = OAciavgP "];
(* Aci curve from state of choice RED *)
ToExpression["OAciuP" <> ToString[Evaluate[State]] <> " = OAciuP "];
(* Aciu curve from state of choice BLUE *)
ToExpression["fmAccP" <> ToString[Evaluate[State]] <> " = fmAccP "];
(* Aci curve Farquhar model for kth areole ci, BLACK *)
ToExpression["OciavgPref" <> ToString[Evaluate[State]] <> " = OciavgPref "];
(* Point data: A vs Ohmic(gas ex) avg ci calculated by Parkhurst
   model from Ocui and assuming giascref from state 1, RED *)
ToExpression["OciavgP" <> ToString[Evaluate[State]] <> " = OciavgP "];
(*Point data: A vs  Ohmic (gas ex) avg ci calculated
   by Parkhurst model all current state measurements, PURPLE *)
ToExpression["OavgciPCor" <> ToString[Evaluate[State]] <> " = OavgciPCor "];
(* Point data: A vs Ohmic(gas ex) avg ci calculated by Parkhurst
   model from OcuiCor and  giascref from state 1, MAGENTA *)
ToExpression["OcuiCorP" <> ToString[Evaluate[State]] <> " = OcuiCorP "]; (* Point
 data: A vs Ohmic (gas ex) upper  ci from giasc walking up from clow, Orange *)
ToExpression["OcuiP" <> ToString[Evaluate[State]] <> " = OcuiP "];
(*Point data: A vs  Ohmic (gas ex) upper  ci, BLUE *)
ToExpression["McckMP" <> ToString[Evaluate[State]] <> " = McckMP "];
(*Point data: A vs true mean areole avg ci, GREEN *)
ToExpression["MccAvP" <> ToString[Evaluate[State]] <> " = MccAvP "];
(*Point data: A vs FM Av inverse ci, BLACK *)
ToExpression["p" <> ToString[Evaluate[State]] <> " = p "];
(* Upper pdf distribution gs *)
ToExpression["pd" <> ToString[Evaluate[State]] <> " = pd "];
(* Lower pdf distribution gs *)
ToExpression["pu" <> ToString[Evaluate[State]] <> " = pu "];
(* Upper areole distribution gs *)
ToExpression["pl" <> ToString[Evaluate[State]] <> " = pl "];
(* Lower areole distribution gs *)
ToExpression["pT" <> ToString[Evaluate[State]] <> " = pT "];
(* Total areole distribution added in parallel gs
 for water loss CO2 gain  and not for inert gas transit *)
ToExpression["pvpd" <> ToString[Evaluate[State]] <> " = pvpd "];
ToExpression["pTk" <> ToString[Evaluate[State]] <> " = pTk "];
```

#### Accumulate Data

*In[•]:=*

```
ToExpression["gmd" <> ToString[Evaluate[State]] <> " = gmd "];
ToExpression["γtd" <> ToString[Evaluate[State]] <> " = γtd "];
ToExpression["Ogias" <> ToString[Evaluate[State]] <> " = Ogias "];
ToExpression["Ogiasc" <> ToString[Evaluate[State]] <> " = Ogiasc "];
ToExpression["OgiascErr" <> ToString[Evaluate[State]] <> " = OgiascErr "];
ToExpression["Odci" <> ToString[Evaluate[State]] <> " = Odci "];
ToExpression["gst" <> ToString[Evaluate[State]] <> " = gst "];
ToExpression["AkGT" <> ToString[Evaluate[State]] <> " = AkGT "];
ToExpression["Egs" <> ToString[Evaluate[State]] <> " = Egs "];
ToExpression["LFA" <> ToString[Evaluate[State]] <> " = LFA "];
ToExpression["LFAErr" <> ToString[Evaluate[State]] <> " = LFAErr "];
ToExpression["ciAvgRefErr" <> ToString[Evaluate[State]] <> " = ciAvgRefErr "];
ToExpression["ciAvgCorErr" <> ToString[Evaluate[State]] <> " = ciAvgCorErr "];
ToExpression["ciUErr" <> ToString[Evaluate[State]] <> " = ciUErr "];
ToExpression["ciLErr" <> ToString[Evaluate[State]] <> " = ciLErr "];
ToExpression["ciUCorErr" <> ToString[Evaluate[State]] <> " = ciUCorErr "];
ToExpression["gsuErr" <> ToString[Evaluate[State]] <> " = gsuErr "];
ToExpression["gsuCorErr" <> ToString[Evaluate[State]] <> " = gsuCorErr "];
ToExpression["NRMSEU" <> ToString[Evaluate[State]] <> " = NRMSEU "];
ToExpression["NRMSEL" <> ToString[Evaluate[State]] <> " = NRMSEL "];
ToExpression["RMSEU" <> ToString[Evaluate[State]] <> " = RMSEU "];
ToExpression["RMSEL" <> ToString[Evaluate[State]] <> " = RMSEL "];
ToExpression["NOdci" <> ToString[Evaluate[State]] <> " = NOdci "];
ToExpression["OgmErr" <> ToString[Evaluate[State]] <> " = OgmErr "];
ToExpression["OgmRefErr" <> ToString[Evaluate[State]] <> " = OgmRefErr "];
ToExpression["OgmCorErr" <> ToString[Evaluate[State]] <> " = OgmCorErr"];
ToExpression["MgmkErr" <> ToString[Evaluate[State]] <> " = MgmkErr "];
ToExpression["MgiasckErr" <> ToString[Evaluate[State]] <> " = MgiasckErr"];
ToExpression["gsET" <> ToString[Evaluate[State]] <> " = gsET "];
ToExpression["VPDM" <> ToString[Evaluate[State]] <> " = VPDM "];
ToExpression["gsETErr" <> ToString[Evaluate[State]] <> " = gsETErr"];
ToExpression["gsErr" <> ToString[Evaluate[State]] <> " = gsErr"];
```

### 5. Create bimodal distribution of stomatal conductances as function of instances on y axis

#### Specify upper and lower gs distributions (normalized to leaf area), alignment (1,0), and # of areoles for discretization (Anum)

*In[•]:=*

```
State = 5;
align = alignlist〚State〛;
(* set alighment to 1 for upper low matched to lower low gs,
or 0 for upper low matched to lower high gs *)
(* number of areoles *)
```

*In[•]:=*

```
ToExpression["γu=" <> "Dsu" <> ToString[Evaluate[State]]]
```

*Out[•]=*

$$0.997356\, e^{-12.5\,(-1+x)^2} + 3.98942\, e^{-200.\,(-0.2+x)^2}$$

*In[•]:=*

```
ToExpression["γl=" <> "Dsl" <> ToString[Evaluate[State]]]
```

*Out[•]=*

$$0.997356\, e^{-12.5\,(-1+x)^2} + 3.98942\, e^{-200.\,(-0.2+x)^2}$$

#### Find normalization condition: Laisk eq 4 such that y axis is proportion of all stomata/leaf area characterized by that conductance value given by the x axis

*In[•]:=*

$$\text{norm} = \text{Re}\left[\int_0^\infty \gamma u \, dx\right]$$

*Out[•]=*

0.999984

*In[•]:=*

```
γun = γu / norm
```

*Out[•]=*

$$1.00002 \left(0.997356\, e^{-12.5\,(-1+x)^2} + 3.98942\, e^{-200.\,(-0.2+x)^2}\right)$$

*In[•]:=*

$$\text{Re}\left[\int_0^\infty \gamma un \, dx\right]$$

*Out[•]=*

1.

```
In[•]:= p = Plot[γun, {x, 0, xrange}, PlotRange → All, PlotStyle → {clist〚State〛, Thick}]
Out[•]=
```

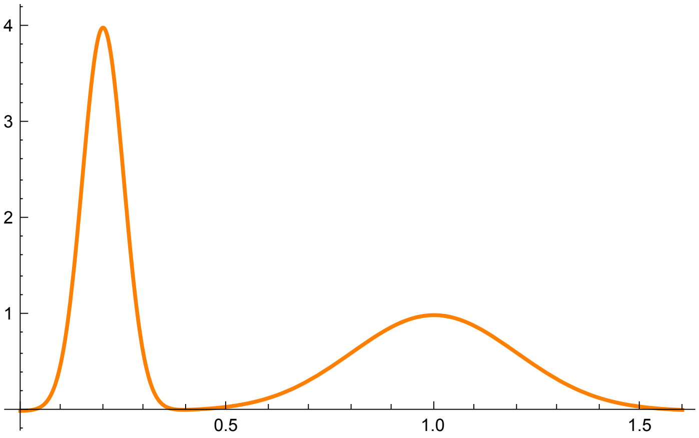


##### What is the mean values of this distribution of conductances?

*In[•]:=* $\text{gsu} = \text{Re}\left[\int_0^{\infty} \gamma\text{un}\, x \, dx\right]$

*Out[•]=*

0.60001

#### Total Conductance two sides plus $\gamma$m (inert gas experiment): find apparent gias from inert gas experiment

##### Try to discretize gs; first find the bounding gs values from low to high that describe equal fractions of leaf area

```
In[•]:= Clear[y]

In[•]:= gint = Table[0, Anum];

In[•]:= areole = Table[0, Anum];
```

*In[•]:=* $\text{Do}\Big[\text{sol} = \text{NSolve}\left[\int_0^{y} \gamma\text{un}\, dx == i / \text{Anum}, y, \text{Reals}\right];$

```
 areole〚i〛 = i / Anum - (i - 1) / Anum;
 y = y /. sol;
 gint〚i〛 = y〚1〛;
 Clear[y], {i, 1, Anum - 1}]
```

*In[•]:=* $\text{SolL} = \text{NSolve}\left[\int_0^{y} \gamma\text{un}\, dx == .99999, y, \text{Reals}\right]$

*Out[•]=*

```
{{y → 1.8215}}
```

*In[•]:=*
```
yL = y /. SolL
```

*Out[•]=*
```
{1.8215}
```

*In[•]:=*
```
gint〚Anum〛 = yL〚1〛
```

*Out[•]=*
```
1.8215
```

##### Find the average value of gs for each of these intervals

*In[•]:=*
```
gdisc = Table[0, Length[gint]];
```

*In[•]:=*

$$\text{gdisc}[\![1]\!] = \text{Re}\left[\int_0^{\text{gint}[\![1]\!]} \gamma\text{un}\; x \, dx\right]$$

*Out[•]=*
```
0.000791218
```

*In[•]:=*

$$\text{Do}\left[\text{gdisc}[\![i]\!] = \text{Re}\left[\int_{\text{gint}[\![i-1]\!]}^{\text{gint}[\![i]\!]} \gamma\text{un}\; x \, dx\right], \{i, 2, \text{Anum}\}\right]$$

##### gdisc are the average conductances for each equal area patch of areole (1/L): sum them up to find the global average (equal weights add to 1)

*In[•]:=*

$$\sum_{i=1}^{\text{Anum}} \text{gdisc}[\![i]\!]$$

*Out[•]=*
```
0.599991
```

---

#### Lower surface

##### Find normalization condition: Laisk eq 4 such that y axis is proportion of all stomata/leaf area characterized by that conductance value given by the x axis

*In[•]:=*

$$\text{norm} = \text{Re}\left[\int_0^{\infty} \gamma\text{l} \, dx\right]$$

*Out[•]=*
```
0.999984
```

*In[•]:=*

$$\gamma\text{ln} = \gamma\text{l} / \text{norm}$$

*Out[•]=*

$$1.00002 \left(0.997356\, e^{-12.5\,(-1+x)^2} + 3.98942\, e^{-200.\,(-0.2+x)^2}\right)$$

*In[•]:=* $\mathbf{Re}\left[\int_0^{\infty} \gamma\mathbf{ln}\, dx\right]$

*Out[•]=*

1.

*In[•]:=*

```
pd = Plot[-γln, {x, 0, xrange}, PlotStyle → {clist〚State〛, Thick}, PlotRange → All]
```

*Out[•]=*

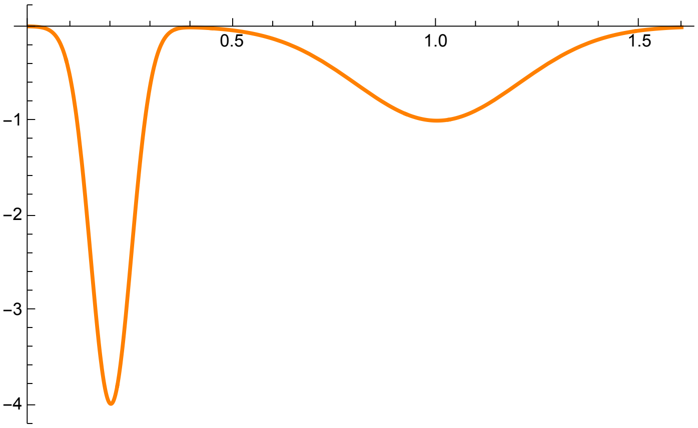



#### What is the mean values of this distribution of conductances?

*In[•]:=* $\mathbf{gsl} = \mathbf{Re}\left[\int_0^{\infty} \gamma\mathbf{ln}\, x\, dx\right]$

*Out[•]=*

0.60001

#### Try to discretize gs; first find the bounding gs values from low to high that describe equal fractions of leaf area

*In[•]:=*

```
Clear[y]
```

*In[•]:=*

```
gintl = Table[0, Anum];
```

*In[•]:=*

```
areole = Table[0, Anum];
```

*In[•]:=* $\mathbf{Do}\Big[\mathbf{sol} = \mathbf{NSolve}\left[\int_0^{y} \gamma\mathbf{ln}\, dx == i / \mathbf{Anum},\ y,\ \mathbf{Reals}\right];$

```
 areole〚i〛 = i / Anum - (i - 1) / Anum;
 y = y /. sol;
 gintl〚i〛 = y〚1〛;
 Clear[y], {i, 1, Anum - 1}]
```

*In[•]:=* $\mathbf{SolL} = \mathbf{NSolve}\left[\int_0^{y} \gamma\mathbf{ln}\, dx == .99999,\ y,\ \mathbf{Reals}\right]$

*Out[•]=*

{{y → 1.8215}}

```
In[•]:= yL = y /. SolL
Out[•]=
        {1.8215}

In[•]:= gintl〚Anum〛 = yL〚1〛
Out[•]=
        1.8215
```

```
In[•]:= AvkMcc = 10^6 Av /. cc → cckM /. cu → calist〚8〛; (* areole scale Farquhar model *)
```

##### Find totals at leaf level for different representations of total A

*In[•]:=*

```
10^6 Total[Aksol] / Anum (* Areole  solutions for Ak *)
```

*Out[•]=*

```
23.214
```

*In[•]:=*

```
10^6 Total[Aktot] (* Sum upper and lower CO2 fluxes for each areole *)
```

*Out[•]=*

```
23.214
```

*In[•]:=*

```
Total[AvkMcc] / Anum
 (* Areole scale Farquahr model mean, should be exactly Aktot *)
```

*Out[•]=*

```
23.214
```

*In[•]:=*

```
10^6 Av /. cc → Total[cckM] / Anum
   (* Farquhar model inverted at leaf scale based on average areole mean ci *)
```

*Out[•]=*

```
23.3051
```

##### Check upper and lower individual areole fluxes of CO2: ‘LFA’ is total absolute fluxes from lower surface as index of how out of EQ ind areoles are.

*In[•]:=*

```
AUksol = Table[0, Anum];
ALksol = Table[0, Anum];
Do[AUksol〚i〛 = gdisc〚i〛/1.6 (cu - ciUk〚i〛) /. cu → calist〚8〛, {i, 1, Anum}];
Do[ALksol〚i〛 = gdiscl〚i〛/1.6 (clow - ciLk〚i〛), {i, 1, Anum}];
AUksol 10^6 Anum;
ALksol 10^6 Anum;
(AUksol + ALksol) 10^6 Anum;
Total[ALksol] (* Expected value zero *)
LFA = Total[Abs[ALksol]] 10^6
```

*Out[•]=*

$1.01644 \times 10^{-20}$

*Out[•]=*

```
6.05225
```

*In[•]:=*

```
LFAErr = 100 LFA / (Total[(AUksol + ALksol)] 10^6 )
```

*Out[•]=*

```
26.0716
```

#### Energy balance at areole scale: simple balance of dominant terms: absorbed radiation, sensible and latent heat: $RN=H+\lambda E$. As the areole heats up, driving

force increases but so does H, leading to inhomogenous Ek.

This is for amphi leaf with same external mole fraction of water vapor on both sides, so just add upper and lower surface areole conductances in parallel and double BL conductance.

```
In[•]:= ETk = Table[0, Anum];

In[•]:= ETUk = Table[0, Anum];
        ETLk = Table[0, Anum];

In[•]:= dXk = Table[0, Anum];
        VPDk = Table[0, Anum];
        Tk = Table[0, Anum];
        RNk = Table[RN, Anum]; (* solving energy balance on leaf area basis *)

In[•]:= H = Table[0, Anum];

In[•]:= Do[Tk〚i〛 = Tl /. FindRoot[RNk〚i〛 ==
             λ ((((1 / (Anum gdisc〚i〛) + δ / cD)^-1) + (1 / (Anum gdiscl〚i〛) + δ / cD)^-1))
                (χ[1, Tl] - χa) + 2 kvh / δ (Tl - Ta),
            {Tl, Ta}, MaxIterations → 200], {i, 1, Anum}]

In[•]:= Do[dXk〚i〛 = (χ[1, Tk〚i〛] - χa), {i, 1, Anum}];

In[•]:= Do[ETk〚i〛 =
          dXk〚i〛 ((((1 / (Anum gdisc〚i〛) + δ / cD)^-1) + (1 / (Anum gdiscl〚i〛) + δ / cD)^-1)), {i,
          1, Anum}]

In[•]:= Do[ETUk〚i〛 = dXk〚i〛 ((1 / (Anum gdisc〚i〛) + δ / cD)^-1), {i, 1, Anum}]

In[•]:= Do[ETLk〚i〛 = dXk〚i〛 ((1 / (Anum gdiscl〚i〛) + δ / cD)^-1), {i, 1, Anum}]

In[•]:= Do[H〚i〛 = 2 kvh / δ (Tk〚i〛 - Ta), {i, 1, Anum}]

In[•]:= Do[VPDk〚i〛 = dXk〚i〛 Patm 10^-3, {i, 1, Anum}]
```

In[•]:= $$\text{dXM} = (1/\text{Anum}) \sum_{i=1}^{\text{Anum}} \text{dXk}[\![i]\!]$$

Out[•]= 0.00911183

In[•]:= $$\text{VPDM} = (1/\text{Anum}) \sum_{i=1}^{\text{Anum}} \text{VPDk}[\![i]\!]$$

Out[•]= 0.923029

#### Find effective upper surface GX gs from upper mean E and mean driving force dX; compare to gsu

*In[•]:=*

$$\mathbf{ETM = (1 / Anum) \sum_{i=1}^{Anum} ETUk[\![i]\!]}$$

*Out[•]=*

0.00325039

*In[•]:=*

$$\mathbf{gsET = \left(\frac{dXM}{ETM} - \frac{\delta}{cD}\right) \verb|^| -1}$$

*Out[•]=*

0.434159

*In[•]:=* **gsu – gsET**

*Out[•]=*

0.165832

#### Find effective lower surface GX gs from upper mean E and mean driving force dX; compare to gsl

*In[•]:=*

$$\mathbf{ETLM = (1 / Anum) \sum_{i=1}^{Anum} ETLk[\![i]\!]}$$

*Out[•]=*

0.00325039

*In[•]:=*

$$\mathbf{gslET = \left(\frac{dXM}{ETLM} - \frac{\delta}{cD}\right) \verb|^| -1}$$

*Out[•]=*

0.434159

*In[•]:=* **gsl – gslET**

*Out[•]=*

0.165832

##### EB plots of VPD and Temperature across areoles

In[•]:=

```
pvpd = ListPlot[VPDk,  PlotStyle → clist〚State〛]
```

Out[•]=

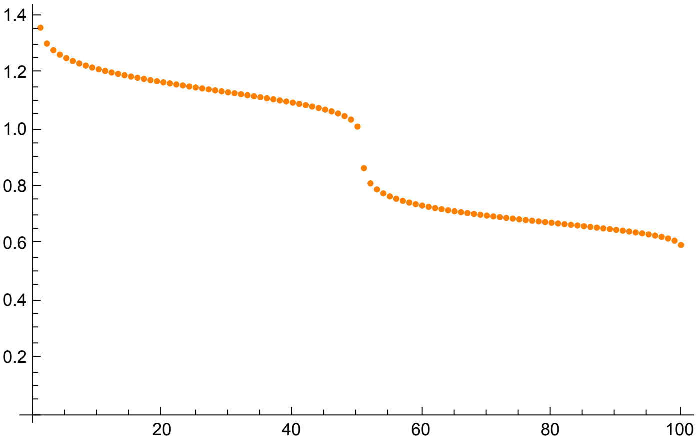


In[•]:=

```
pTk = ListPlot[Tk - 273.15, PlotStyle → clist〚State〛]
```

Out[•]=

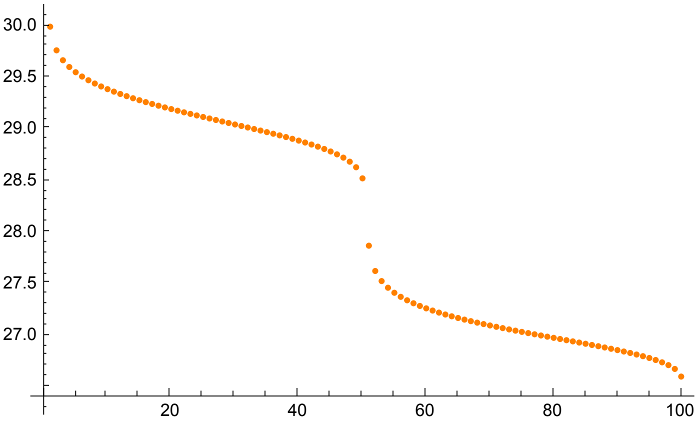


---

### Find Ohmic Equivalent terms as observed by gas exchange, or as corrected by giascref  from prior experiment (O_Ref) or giascRef and walked up from CiL==CL (O_Cor).

### Note that nice to show that 1D average Ohmic framework holds for calculations that involve avg c co2

#### concentrations, homogenous conductances (giasc, gm) even if A non-homogenous?

#### That is, if ciu=cu-A/gsu is broken and ciu not equal to mean areole ciu Mciuk, does Mciavg=Mciuk-AkGT/3 giasc? Or, does InvFM(MAk)=Mcck=Mciuk-MAk(1/(3 giasc)+1/gm)? In Words: Does inverse model of mean A give a cc equal to the mean cc across all areoles, and is this equal to the mean ciu across all areoles expected from the drop in Co2 from mean A and true gias,c and gm?

```
In[•]:= AkGT = Total[Aktot];
        (* Gas ex measures total CO2 flux into leaf: for some experiments lower
           is net zero aso thia represents total CO2 into upper surface *)
```

##### Ohmic model ci,u based on observed upper surface GX inferences (AkGT, gsET)

```
In[•]:= Ocui = cu - 1.6 AkGT / gsET /. cu → calist〚8〛
Out[•]=
        0.00031445
```

##### Ohmic ci,l based on zero lower net flux

```
In[•]:= Ocli = clow ;(* Ohmic lower ci*)
```

##### Delta ci from Ohmic models

```
In[•]:= Odci = Ocui - Ocli; (*Ohmic delta ci through leaf*)
```

##### Find Ohmic gias in water units from Parkhurst model of ci with uptake from one surface

```
In[•]:= ORiasc = 2 Odci / AkGT (* Ohmic IAS Res to co2 based on Parkhurst idea that for
            homogeneous uptake through thickness avg co2 mol travels half distance *)
Out[•]=
        -1.10412
```

```
In[•]:= Ogiasc = 1 / ORiasc (* compare to giasc *)
Out[•]=
        -0.905696

In[•]:= ORias = ORiasc / 1.6 (* Ohmic IAS Res to H2O*)
Out[•]=
        -0.690077

In[•]:= Ogias = 1 / ORias (* Ohmic gias for water, compare to gias *)
Out[•]=
        -1.44911

In[•]:= Oavgci = Ocui - AkGT / (3 Ogiasc)
Out[•]=
        0.000322994
```

##### Ohmic average ci and cui computed using ‘true’ reference giasc

##### State 1 only: Set giascref value to current giasc

```
In[•]:= OgiascRef = If[State == 1, Ogiasc, OgiascRef] (* Set ref value for remaining sims *)
Out[•]=
        2.1664

In[•]:= OcuiCor = clow + AkGT / (2 OgiascRef)
           (* Ohmic upper ci 'corrected' for unsat with reference state Ogiasc *)
Out[•]=
        0.000332623

In[•]:= OavgciRef = Ocui - AkGT / (3 OgiascRef)
           (* Ohmic avg ci using a giascref measured in first state and assumed
             constant - but if mde this correction would also correct cui, as below *)
Out[•]=
        0.000310878

In[•]:= OavgciCor = OcuiCor - AkGT / (3 OgiascRef)
           (* Ohmic avg ci 'corrected' for unsat with reference state giasc *)
Out[•]=
        0.000329051
```

#### Areole (true) ci measures and aggregates (mean across areoles ))

```
In[•]:= ciukM = Total[ciUk] / Anum;

In[•]:= cilkM = Total[ciLk] / Anum;

In[•]:= McckM = Total[cckM] / Anum ; (* mean of cc's across areoles *)

In[•]:= McikM = Total[cikM] / Anum; (* mean of average ci's across areoles *)
```

```
In[•]:= dcikM = Total[dcik] / Anum; (* average dci across all areoles *)

In[•]:= Mgmk = AkGT / (McikM - McckM)
Out[•]=
        0.2

In[•]:= Mgiasck = AkGT / (3 (ciukM - McikM))
Out[•]=
        1.57031

In[•]:= MgmkErr = (gm - Mgmk) / gm;
        MgiasckErr = (giasc - Mgiasck) / giasc;
```

##### Inverse modeling of Ohmic avg ci, ciu, cc from true FM fed A averaged across leaf surface and true gm, giasc compared to areole mean quantities:<br>Expected to hold for all sims (Check) as products of areole specific properties with constants (gm, giasc) should be well-behaved.

```
In[•]:= MccAv = cc /. FindRoot[AkGT == Av, {cc, McckM}]
Out[•]=
        0.000191095

In[•]:= MciAv = MccAv + AkGT / gm
Out[•]=
        0.000307165

In[•]:= MciAVErr = 100 (McikM - MciAv) / McikM
Out[•]=
        0.250985

In[•]:= MciuAv = MciAv + AkGT / (3 giasc)
Out[•]=
        0.000312093

In[•]:= MciuAvErr = 100 (ciukM - MciuAv) / ciukM
Out[•]=
        0.247032
```

##### Ohmic gm inference based on current observed gias,c AkGT and inverted FM to get Ohmic cc (MccAv)

```
In[•]:= Ogm = AkGT / (Oavgci - MccAv) (* Allows giasc to change in reponse to info about
            dci from zero net lower flux and so absorb error: expect compensates *)
Out[•]=
        0.175999
```

#### Ohmic gm from Ocui and gias,c corrected back to ref state

*In[•]:=*

```
OgmRef = AkGT / (OavgciRef - MccAv) (* using ref state from
    first run should lead to large errors as distribution changes *)
```

*Out[•]=*

```
0.1938
```

#### Ohmic gm from cui walked up from cL and gias,c corrected back to ref state

*In[•]:=*

```
OgmCor = AkGT / (OavgciCor - MccAv)
```

*Out[•]=*

```
0.168271
```

#### Ohmic errors relative to true areole means: This comparison is valid if areole means behave well above

*In[•]:=*

```
ciAvgRefErr = 100 (MciAv - OavgciRef) / MciAv
    (* Percent error of average ci walked down from Ociu and ref giasc *)
```

*Out[•]=*

```
-1.20885
```

*In[•]:=*

```
ciAvgCorErr = 100 (MciAv - OavgciCor) / MciAv
    (* Percent error of average ci walked down from OciuCor and ref giasc *)
```

*Out[•]=*

```
-7.12531
```

*In[•]:=*

```
ciUErr =  100 (ciukM - Ocui) / ciukM
    (* Percent error of upper ci calculated gas ex vs true areole mean value *)
```

*Out[•]=*

```
-0.506423
```

*In[•]:=*

```
ciLErr = 100 (cilkM - Ocli) / cilkM
```

*Out[•]=*

```
-7.13367
```

*In[•]:=*

```
ciUCorErr =
 100 (ciukM - OcuiCor) / ciukM (* Error in ciu walked up from clow with giascref *)
```

*Out[•]=*

```
-6.31508
```

```
In[•]:= gsuErr = 100 (gsu - (1.6 AkGT / (cu - MciuAv))) / gsu /.
          cu → calist〚8〛 (* Percent error in gsu relative to value that gives correct
            Fm expected value in OHmic calculation: gsu is true average for surface,
           but as it is variable at areole level and A is too so the ratio of the
            averages misbehaves. Suppressing as not sure makes sense to show? *)
Out[•]=
        29.5795

In[•]:= gsErr = 100 (gsET - gsu) / gsu (* Error in apparent gsET vs true gsu *)
Out[•]=
        -27.6391

In[•]:= gsuCorErr =
         100 (gsu - (1.6 AkGT / (cu - OcuiCor))) / gsu /. cu → calist〚8〛 (*error in inferenece
            of gsu based on correcting from lower surface with ref giasc *)
Out[•]=
        8.12149

In[•]:= NOdci = Odci / dcikM (* cui-clow relative to true mean areole dci *)
Out[•]=
        -1.73382

In[•]:= OgmErr = 100 (gm - Ogm) / gm
Out[•]=
        12.0006

In[•]:= OgmRefErr = 100 (gm - OgmRef) / gm
Out[•]=
        3.0999

In[•]:= OgmCorErr = 100 (gm - OgmCor) / gm
Out[•]=
        15.8647

In[•]:= OgiascErr = 100 (giasc - Ogiasc) / giasc;
```

#### Plot A/ci results

```
In[•]:= fmcc = 10^-6 Table[10 i, {i, 1, 40}];

In[•]:= fmA = Av /. cc → fmcc;

In[•]:= fmAcc = Transpose[{fmcc, fmA}];
        fmAccP = ListPlot[fmAcc, PlotStyle → Black, Joined → True];
        (* True Farquhar model A/ci relation at areole scale *)

In[•]:= OciavgP = ListPlot[{{Oavgci, AkGT}}, PlotStyle → Purple]; (* find avg ci
         from PM and walking down from ciu using giasc from current state *)
```

```
In[•]:= OciavgPref = ListPlot[{{OavgciRef, AkGT}}, PlotStyle → Red];
        (* find avg ci from PM and walking down from ciu using
         a giascref from ref state and assuming does not change. *)

In[•]:= OavgciPCor = ListPlot[{{OavgciCor, AkGT}}, PlotStyle → Magenta];

In[•]:= OcuiCorP = ListPlot[{{OcuiCor, AkGT}}, PlotStyle → Orange];
        (* find ciu from PM and walking up from cil using giasc,ref from ref state. *)

In[•]:= OcuiP = ListPlot[{{Ocui, AkGT}}, PlotStyle → Blue]; (* gas x cui *)

In[•]:= McckMP = ListPlot[{{McckM, AkGT}}, PlotStyle → Green];
        (* Measured A vs actual mean areole average ci*)

In[•]:= MccAvP = ListPlot[{{MccAv, AkGT}}, PlotStyle → Black];
        (* Measured A vs FM Av inverse ci*)

In[•]:= Show[MccAvP, McckMP]
```

Out[•]=

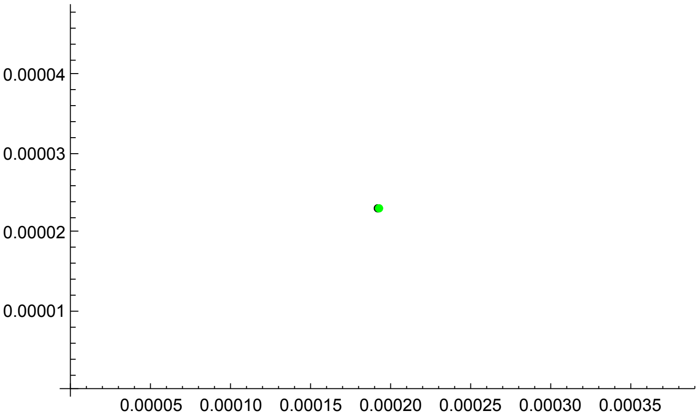


```
In[•]:= Show[fmAccP, OciavgP, OciavgPref, OcuiCorP, OcuiP, OavgciPCor, MccAvP]
```

Out[•]=

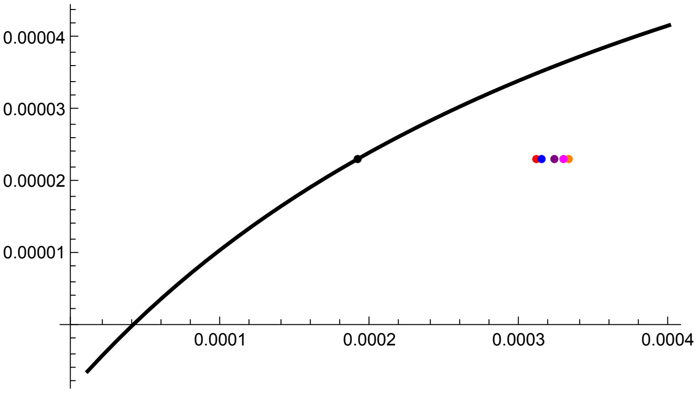


Scaled A/ci curves at areole scale: ‘acik’ is areole avg ci and A from solution so should follow FM; aciUk is ciU vs sum of upper and lower fluxes (should be equal to Aksol) but will show deviation from FM to extent lower fluxes non-zero.

```
In[•]:= Acik = Transpose[{10^6 cikM, 10^6 Aksol}];
        AciUk = Transpose[{10^6 ciUk, 10^6 Anum Aktot}];
        AUciUk = Transpose[{10^6 ciUk, 10^6 Anum AUksol}];

In[•]:= AcikP = ListPlot[Acik, PlotStyle → {Red, Thick}];

In[•]:= AciUkP = ListPlot[AciUk, PlotStyle → {Blue, Thick}];

In[•]:= AUciUkP = ListPlot[AUciUk, PlotStyle → {Magenta, Thick}];

In[•]:= scfmAci = Transpose[{10^6 fmcc, 10^6 fmA}];
        scfmAciP = ListPlot[scfmAci, PlotStyle → {Black, Thick}, Joined → True];
        (* True Farquhar model A/ci relation at areole scale *)

In[•]:= scOciavgPref = ListPlot[{{10^6 OavgciRef, 10^6 AkGT}},
           PlotStyle → Red, PlotMarkers → "OpenMarkers"]; (* find avg ci
         from PM and walking down from ciu using a giasc from ref state  *)

In[•]:= scOcuiP = ListPlot[{{10^6 Ocui, 10^6 AkGT}},
           PlotStyle → Blue, PlotMarkers → "OpenMarkers"]; (* gas x cui *)
```

In[●]:=
```
Show[scfmAciP, AUciUkP, AciUkP, AcikP, scOcuiP,
 scOciavgPref, PlotRange → All, AxesOrigin → {0, 0},
 AxesStyle → Directive[Black, 28], ImageSize → 600, AspectRatio → 1]
```

Out[●]=

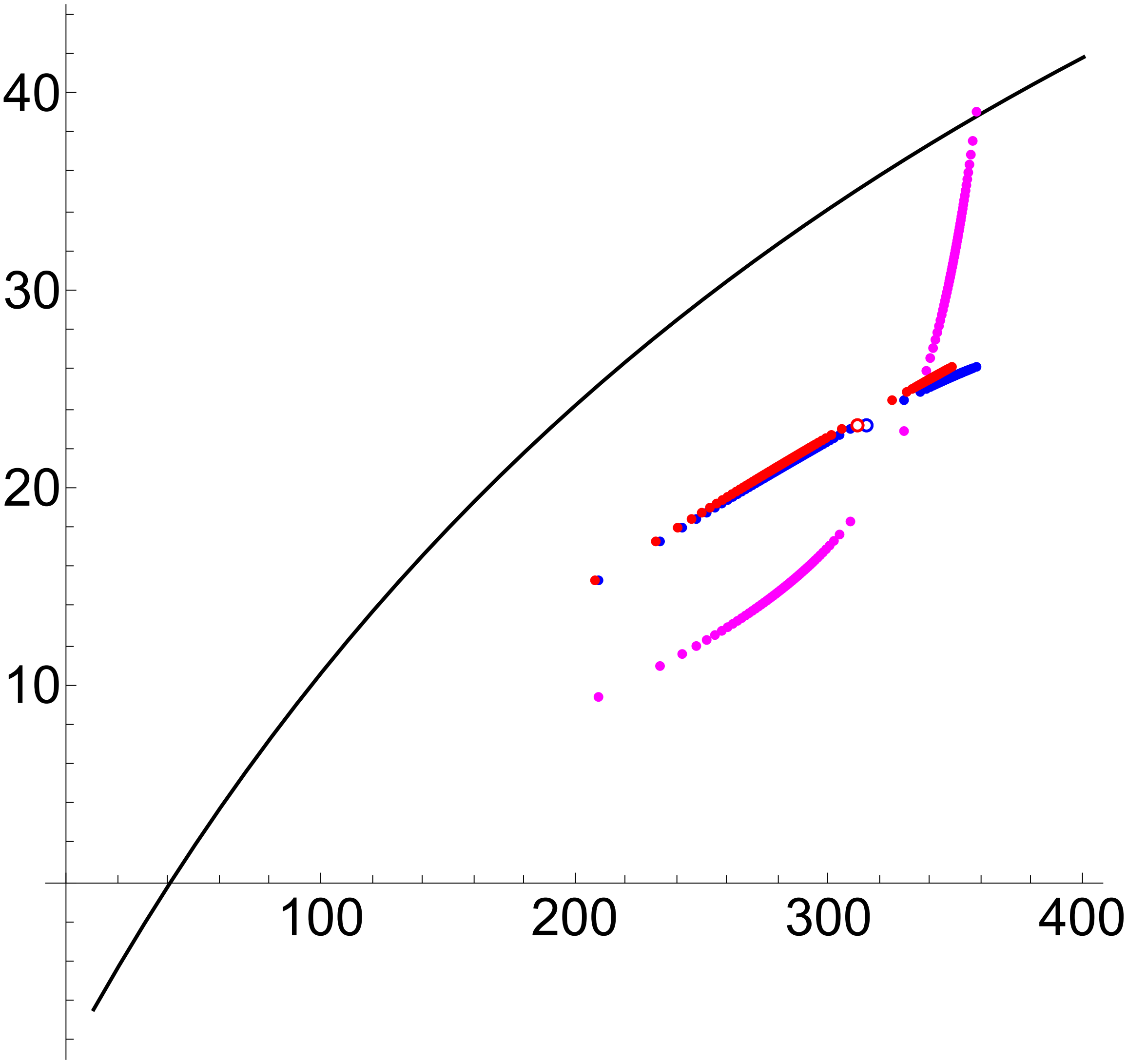


#### Build A Oci_avg curve from all solutions

In[●]:=
```
sol〚1〛;
```

In[●]:=
```
AllOcui = Table[0, Length[calist]];
AllOavgci = Table[0, Length[calist]];
AllAkGT = Table[0, Length[calist]];
```

*In[•]:=*

```
Do[ca = calist〚j〛;
 Aksol = Ak /. sol〚j〛 /. cu → calist〚j〛;
 fcsol = fc /. sol〚j〛 /. cu → calist〚j〛;
 ciUk = fcsol /. z → 0 /. cu → calist〚j〛;
 ciLk = fcsol /. z → L /. cu → calist〚j〛;
 clow = cl /. sol〚j〛 /. cu → calist〚j〛;
 AkGT = Total[Aksol] / Anum;
 Ocui = cu - 1.6 AkGT / gsET (* Ohmic upper ci*) /. cu → calist〚j〛;
 Oavgci = Ocui - AkGT / (3 Ogiasc);
 AllOcui〚j〛 = Ocui;
 AllOavgci〚j〛 = Oavgci;
 AllAkGT〚j〛 = AkGT;
 OAciu = Transpose[{AllOcui, AllAkGT}];
 OAciavg = Transpose[{AllOavgci, AllAkGT}], {j, 1, Length[calist]}]
```

*In[•]:=*

```
OAciavgP = ListPlot[OAciavg, PlotStyle → Red, Joined → True];
(* State 1 ref curve avg ci PM model and gasx cui *)
OAciuP = ListPlot[OAciu, PlotStyle → Blue, Joined → True];
(* State 1 ref curve gasx cui *)
```

Black line is Farquhar model and areole scale true relation, Red is gas ex A/ci based on Ohmic ci_avg using Ogiasc, Blue is Ohmic A/ciu.

*In[•]:=*

```
Show[OAciuP, fmAccP, OAciavgP, PlotRange → All]
```

*Out[•]=*

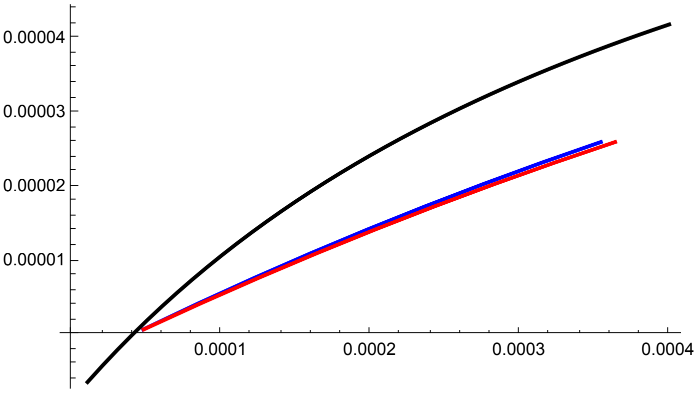



*In[•]:=*

```
Egs = gsu;
```

#### Accumulate Plots: avgciAciP and ciAciP are state 1 ref curves

*In[•]:=*

```
ToExpression["OAciavgP" <> ToString[Evaluate[State]] <> " = OAciavgP "];
(* Aci curve from state of choice RED *)
ToExpression["OAciuP" <> ToString[Evaluate[State]] <> " = OAciuP "];
(* Aciu curve from state of choice BLUE *)
ToExpression["fmAccP" <> ToString[Evaluate[State]] <> " = fmAccP "];
(* Aci curve Farquhar model for kth areole ci, BLACK *)
ToExpression["OciavgPref" <> ToString[Evaluate[State]] <> " = OciavgPref "];
(* Point data: A vs Ohmic(gas ex) avg ci calculated by Parkhurst
   model from Ocui and assuming giascref from state 1, RED *)
ToExpression["OciavgP" <> ToString[Evaluate[State]] <> " = OciavgP "];
(*Point data: A vs  Ohmic (gas ex) avg ci calculated
   by Parkhurst model all current state measurements, PURPLE *)
ToExpression["OavgciPCor" <> ToString[Evaluate[State]] <> " = OavgciPCor "];
(* Point data: A vs Ohmic(gas ex) avg ci calculated by Parkhurst
   model from OcuiCor and  giascref from state 1, MAGENTA *)
ToExpression["OcuiCorP" <> ToString[Evaluate[State]] <> " = OcuiCorP "]; (* Point
 data: A vs Ohmic (gas ex) upper  ci from giasc walking up from clow, Orange *)
ToExpression["OcuiP" <> ToString[Evaluate[State]] <> " = OcuiP "];
(*Point data: A vs  Ohmic (gas ex) upper  ci, BLUE *)
ToExpression["McckMP" <> ToString[Evaluate[State]] <> " = McckMP "];
(*Point data: A vs true mean areole avg ci, GREEN *)
ToExpression["MccAvP" <> ToString[Evaluate[State]] <> " = MccAvP "];
(*Point data: A vs FM Av inverse ci, BLACK *)
ToExpression["p" <> ToString[Evaluate[State]] <> " = p "];
(* Upper pdf distribution gs *)
ToExpression["pd" <> ToString[Evaluate[State]] <> " = pd "];
(* Lower pdf distribution gs *)
ToExpression["pu" <> ToString[Evaluate[State]] <> " = pu "];
(* Upper areole distribution gs *)
ToExpression["pl" <> ToString[Evaluate[State]] <> " = pl "];
(* Lower areole distribution gs *)
ToExpression["pT" <> ToString[Evaluate[State]] <> " = pT "];
(* Total areole distribution added in parallel gs
 for water loss CO2 gain  and not for inert gas transit *)
ToExpression["pvpd" <> ToString[Evaluate[State]] <> " = pvpd "];
ToExpression["pTk" <> ToString[Evaluate[State]] <> " = pTk "];
```

#### Accumulate Data

```
In[•]:= ToExpression["gmd" <> ToString[Evaluate[State]] <> " = gmd "];
ToExpression["γtd" <> ToString[Evaluate[State]] <> " = γtd "];
ToExpression["Ogias" <> ToString[Evaluate[State]] <> " = Ogias "];
ToExpression["Ogiasc" <> ToString[Evaluate[State]] <> " = Ogiasc "];
ToExpression["OgiascErr" <> ToString[Evaluate[State]] <> " = OgiascErr "];
ToExpression["Odci" <> ToString[Evaluate[State]] <> " = Odci "];
ToExpression["gst" <> ToString[Evaluate[State]] <> " = gst "];
ToExpression["AkGT" <> ToString[Evaluate[State]] <> " = AkGT "];
ToExpression["Egs" <> ToString[Evaluate[State]] <> " = Egs "];
ToExpression["LFA" <> ToString[Evaluate[State]] <> " = LFA "];
ToExpression["LFAErr" <> ToString[Evaluate[State]] <> " = LFAErr "];
ToExpression["ciAvgRefErr" <> ToString[Evaluate[State]] <> " = ciAvgRefErr "];
ToExpression["ciAvgCorErr" <> ToString[Evaluate[State]] <> " = ciAvgCorErr "];
ToExpression["ciUErr" <> ToString[Evaluate[State]] <> " = ciUErr "];
ToExpression["ciLErr" <> ToString[Evaluate[State]] <> " = ciLErr "];
ToExpression["ciUCorErr" <> ToString[Evaluate[State]] <> " = ciUCorErr "];
ToExpression["gsuErr" <> ToString[Evaluate[State]] <> " = gsuErr "];
ToExpression["gsuCorErr" <> ToString[Evaluate[State]] <> " = gsuCorErr "];
ToExpression["NRMSEU" <> ToString[Evaluate[State]] <> " = NRMSEU "];
ToExpression["NRMSEL" <> ToString[Evaluate[State]] <> " = NRMSEL "];
ToExpression["RMSEU" <> ToString[Evaluate[State]] <> " = RMSEU "];
ToExpression["RMSEL" <> ToString[Evaluate[State]] <> " = RMSEL "];
ToExpression["NOdci" <> ToString[Evaluate[State]] <> " = NOdci "];
ToExpression["OgmErr" <> ToString[Evaluate[State]] <> " = OgmErr "];
ToExpression["OgmRefErr" <> ToString[Evaluate[State]] <> " = OgmRefErr "];
ToExpression["OgmCorErr" <> ToString[Evaluate[State]] <> " = OgmCorErr"];
ToExpression["MgmkErr" <> ToString[Evaluate[State]] <> " = MgmkErr "];
ToExpression["MgiasckErr" <> ToString[Evaluate[State]] <> " = MgiasckErr"];
ToExpression["gsET" <> ToString[Evaluate[State]] <> " = gsET "];
ToExpression["VPDM" <> ToString[Evaluate[State]] <> " = VPDM "];
ToExpression["gsETErr" <> ToString[Evaluate[State]] <> " = gsETErr"];
ToExpression["gsErr" <> ToString[Evaluate[State]] <> " = gsErr"];
```

### 6. Create bimodal distribution of stomatal conductances as function of instances on y axis

#### Specify upper and lower gs distributions (normalized to leaf area), alignment (1,0), and # of areoles for discretization (Anum)

*In[•]:=*

```
State = 6;
align = alignlist〚State〛;
(* set alighment to 1 for upper low matched to lower low gs,
or 0 for upper low matched to lower high gs *)
(* number of areoles *)
```

*In[•]:=*

```
ToExpression["γu=" <> "Dsu" <> ToString[Evaluate[State]]]
```

*Out[•]=*

$$0.997356\, e^{-12.5\,(-1.1+x)^2} + 6.64904\, e^{-555.556\,(-0.1+x)^2}$$

*In[•]:=*

```
ToExpression["γl=" <> "Dsl" <> ToString[Evaluate[State]]]
```

*Out[•]=*

$$0.997356\, e^{-12.5\,(-1.1+x)^2} + 6.64904\, e^{-555.556\,(-0.1+x)^2}$$

#### Find normalization condition: Laisk eq 4 such that y axis is proportion of all stomata/leaf area characterized by that conductance value given by the x axis

*In[•]:=*

$$\text{norm} = \text{Re}\left[\int_0^{\infty} \gamma u \, dx\right]$$

*Out[•]=*

0.999785

*In[•]:=*

```
γun = γu / norm
```

*Out[•]=*

$$1.00021 \left(0.997356\, e^{-12.5\,(-1.1+x)^2} + 6.64904\, e^{-555.556\,(-0.1+x)^2}\right)$$

*In[•]:=*

$$\text{Re}\left[\int_0^{\infty} \gamma un \, dx\right]$$

*Out[•]=*

1.

*In[•]:=*

```
p = Plot[γun, {x, 0, xrange}, PlotRange → All, PlotStyle → {clist〚State〛, Thick}]
```

*Out[•]=*

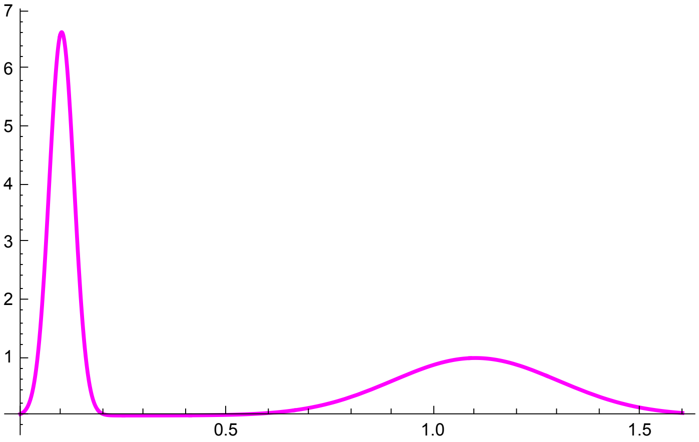


##### What is the mean values of this distribution of conductances?

*In[•]:=* $\text{gsu} = \text{Re}\left[\int_0^\infty \gamma\text{un}\, x\, dx\right]$

*Out[•]=*

0.60013

#### Total Conductance two sides plus $\gamma$m (inert gas experiment): find apparent gias from inert gas experiment

##### Try to discretize gs; first find the bounding gs values from low to high that describe equal fractions of leaf area

*In[•]:=*

```
Clear[y]
```

*In[•]:=*

```
gint = Table[0, Anum];
```

*In[•]:=*

```
areole = Table[0, Anum];
```

*In[•]:=* $\text{Do}\Big[\text{sol} = \text{NSolve}\left[\int_0^y \gamma\text{un}\, dx == i / \text{Anum}, y, \text{Reals}\right];$

```
 areole〚i〛 = i / Anum - (i - 1) / Anum;
 y = y /. sol;
 gint〚i〛 = y〚1〛;
 Clear[y], {i, 1, Anum - 1}]
```

*In[•]:=* $\text{SolL} = \text{NSolve}\left[\int_0^y \gamma\text{un}\, dx == .99999, y, \text{Reals}\right]$

*Out[•]=*

{{y → 1.92151}}

*In[•]:=* **yL = y /. SolL**

*Out[•]=*

{1.92151}

*In[•]:=* **gint⟦Anum⟧ = yL⟦1⟧**

*Out[•]=*

1.92151

##### Find the average value of gs for each of these intervals

*In[•]:=* **gdisc = Table[0, Length[gint]];**

*In[•]:=* $\text{gdisc}[\![1]\!] = \text{Re}\left[\int_{0}^{\text{gint}[\![1]\!]} \gamma\text{un}\; x \, dx\right]$

*Out[•]=*

0.00028365

*In[•]:=* $\text{Do}\left[\text{gdisc}[\![i]\!] = \text{Re}\left[\int_{\text{gint}[\![i-1]\!]}^{\text{gint}[\![i]\!]} \gamma\text{un}\; x \, dx\right], \{i, 2, \text{Anum}\}\right]$

##### gdisc are the average conductances for each equal area patch of areole (1/L): sum them up to find the global average (equal weights add to 1)

*In[•]:=* $\sum_{i=1}^{\text{Anum}} \text{gdisc}[\![i]\!]$

*Out[•]=*

0.600111

---

#### Lower surface

##### Find normalization condition: Laisk eq 4 such that y axis is proportion of all stomata/leaf area characterized by that conductance value given by the x axis

*In[•]:=* $\text{norm} = \text{Re}\left[\int_{0}^{\infty} \gamma\text{l} \, dx\right]$

*Out[•]=*

0.999785

*In[•]:=* $\gamma\text{ln} = \gamma\text{l} / \text{norm}$

*Out[•]=*

$1.00021 \left(0.997356\, e^{-12.5\,(-1.1+x)^2} + 6.64904\, e^{-555.556\,(-0.1+x)^2}\right)$

*In[•]:=* $\mathrm{Re}\left[\int_0^\infty \gamma ln \, dx\right]$

*Out[•]=*

1.

*In[•]:=*

```
pd = Plot[-γln, {x, 0, xrange}, PlotStyle → {clist〚State〛, Thick}, PlotRange → All]
```

*Out[•]=*

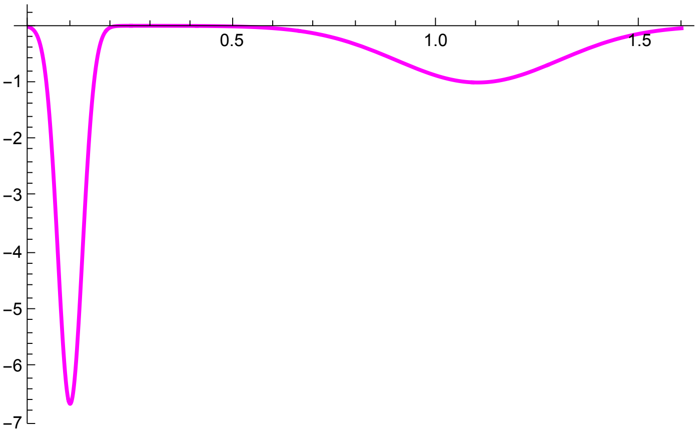



#### What is the mean values of this distribution of conductances?

*In[•]:=* $gsl = \mathrm{Re}\left[\int_0^\infty \gamma ln \; x \, dx\right]$

*Out[•]=*

0.60013

#### Try to discretize gs; first find the bounding gs values from low to high that describe equal fractions of leaf area

*In[•]:=*

```
Clear[y]
```

*In[•]:=*

```
gintl = Table[0, Anum];
```

*In[•]:=*

```
areole = Table[0, Anum];
```

*In[•]:=* $\mathrm{Do}\Big[sol = \mathrm{NSolve}\left[\int_0^y \gamma ln \, dx == i / Anum, y, \mathrm{Reals}\right];$

```
 areole〚i〛 = i / Anum - (i - 1) / Anum;
 y = y /. sol;
 gintl〚i〛 = y〚1〛;
 Clear[y], {i, 1, Anum - 1}]
```

*In[•]:=* $SolL = \mathrm{NSolve}\left[\int_0^y \gamma ln \, dx == .99999, y, \mathrm{Reals}\right]$

*Out[•]=*

{{y → 1.92151}}

*In[•]:=*
```
yL = y /. SolL
```

*Out[•]=*
```
{1.92151}
```

*In[•]:=*
```
gintl〚Anum〛 = yL〚1〛
```

*Out[•]=*
```
1.92151
```

#### Find the average value of gs for each of these intervals

*In[•]:=*
```
gdiscL = Table[0, Length[gint]];
```

*In[•]:=*
```
gdiscl = Table[0, Length[gint]];
```

*In[•]:=*
$$\text{gdiscL}[\![1]\!] = \text{Re}\left[\int_{0}^{\text{gintl}[\![1]\!]} \gamma\text{ln}\; x \, dx\right]$$

*Out[•]=*
```
0.00028365
```

*In[•]:=*
$$\text{Do}\left[\text{gdiscL}[\![i]\!] = \text{Re}\left[\int_{\text{gintl}[\![i-1]\!]}^{\text{gintl}[\![i]\!]} \gamma\text{ln}\; x \, dx\right], \{i, 2, \text{Anum}\}\right]$$

#### gdisc are the average conductances for each equal area patch of areole (1/L): sum them up to find the global average (equal weights add to 1)

*In[•]:=*
$$\sum_{i=1}^{\text{Anum}} \text{gdiscL}[\![i]\!]$$

*Out[•]=*
```
0.600111
```

#### Both gdisc gdiscL run low to high: To invert gdiscl for unaligned, or preserve order for aligned

```
In[•]:= AvkMcc = 10^6 Av /. cc → cckM /. cu → calist〚8〛; (* areole scale Farquhar model *)
```

##### Find totals at leaf level for different representations of total A

*In[•]:=*

```
10^6 Total[Aksol] / Anum (* Areole  solutions for Ak *)
```

*Out[•]=*

```
21.3049
```

*In[•]:=*

```
10^6 Total[Aktot] (* Sum upper and lower CO2 fluxes for each areole *)
```

*Out[•]=*

```
21.3049
```

*In[•]:=*

```
Total[AvkMcc] / Anum
 (* Areole scale Farquahr model mean, should be exactly Aktot *)
```

*Out[•]=*

```
21.3049
```

*In[•]:=*

```
10^6 Av /. cc → Total[cckM] / Anum
   (* Farquhar model inverted at leaf scale based on average areole mean ci *)
```

*Out[•]=*

```
21.6071
```

##### Check upper and lower individual areole fluxes of CO2: ‘LFA’ is total absolute fluxes from lower surface as index of how out of EQ ind areoles are.

*In[•]:=*

```
AUksol = Table[0, Anum];
ALksol = Table[0, Anum];
Do[AUksol〚i〛 = gdisc〚i〛/1.6 (cu - ciUk〚i〛) /. cu → calist〚8〛, {i, 1, Anum}];
Do[ALksol〚i〛 = gdiscl〚i〛/1.6 (clow - ciLk〚i〛), {i, 1, Anum}];
AUksol 10^6 Anum;
ALksol 10^6 Anum;
(AUksol + ALksol) 10^6 Anum;
Total[ALksol] (* Expected value zero *)
LFA = Total[Abs[ALksol]] 10^6
```

*Out[•]=*

$-4.23516 \times 10^{-21}$

*Out[•]=*

```
6.24939
```

*In[•]:=*

```
LFAErr = 100 LFA / (Total[(AUksol + ALksol)] 10^6 )
```

*Out[•]=*

```
29.3331
```

#### Energy balance at areole scale: simple balance of dominant terms: absorbed radiation, sensible and latent heat: $RN=H+\lambda E$. As the areole heats up, driving

force increases but so does H, leading to inhomogenous Ek.

This is for amphi leaf with same external mole fraction of water vapor on both sides, so just add upper and lower surface areole conductances in parallel and double BL conductance.

```
In[•]:= ETk = Table[0, Anum];

In[•]:= ETUk = Table[0, Anum];
        ETLk = Table[0, Anum];

In[•]:= dXk = Table[0, Anum];
        VPDk = Table[0, Anum];
        Tk = Table[0, Anum];
        RNk = Table[RN, Anum]; (* solving energy balance on leaf area basis *)

In[•]:= H = Table[0, Anum];

In[•]:= Do[Tk〚i〛 = Tl /. FindRoot[RNk〚i〛 ==
             λ ((((1 / (Anum gdisc〚i〛) + δ / cD) ^ -1) + (1 / (Anum gdiscl〚i〛) + δ / cD) ^ -1))
                (χ[1, Tl] - χa) + 2 kvh / δ (Tl - Ta),
            {Tl, Ta}, MaxIterations → 200], {i, 1, Anum}]

In[•]:= Do[dXk〚i〛 = (χ[1, Tk〚i〛] - χa), {i, 1, Anum}];

In[•]:= Do[ETk〚i〛 =
          dXk〚i〛 ((((1 / (Anum gdisc〚i〛) + δ / cD) ^ -1) + (1 / (Anum gdiscl〚i〛) + δ / cD) ^ -1)), {i,
          1, Anum}]

In[•]:= Do[ETUk〚i〛 = dXk〚i〛 ((1 / (Anum gdisc〚i〛) + δ / cD) ^ -1), {i, 1, Anum}]

In[•]:= Do[ETLk〚i〛 = dXk〚i〛 ((1 / (Anum gdiscl〚i〛) + δ / cD) ^ -1), {i, 1, Anum}]

In[•]:= Do[H〚i〛 = 2 kvh / δ (Tk〚i〛 - Ta), {i, 1, Anum}]

In[•]:= Do[VPDk〚i〛 = dXk〚i〛 Patm 10 ^ -3, {i, 1, Anum}]
```

In[•]:= $dXM = (1 / Anum) \sum_{i=1}^{Anum} dXk[\![i]\!]$

Out[•]=

0.00980295

In[•]:= $VPDM = (1 / Anum) \sum_{i=1}^{Anum} VPDk[\![i]\!]$

Out[•]=

0.993038

#### Find effective upper surface GX gs from upper mean E and mean driving force dX; compare to gsu

*In[•]:=* $\mathbf{ETM = (1 / Anum) \sum_{i=1}^{Anum} ETUk[\![i]\!]}$

*Out[•]=*

0.00291279

*In[•]:=* $\mathbf{gsET = \left(\frac{dXM}{ETM} - \frac{\delta}{cD}\right)\text{\textasciicircum}-1}$

*Out[•]=*

0.348981

*In[•]:=* **gsu – gsET**

*Out[•]=*

0.25113

#### Find effective lower surface GX gs from upper mean E and mean driving force dX; compare to gsl

*In[•]:=* $\mathbf{ETLM = (1 / Anum) \sum_{i=1}^{Anum} ETLk[\![i]\!]}$

*Out[•]=*

0.00291279

*In[•]:=* $\mathbf{gslET = \left(\frac{dXM}{ETLM} - \frac{\delta}{cD}\right)\text{\textasciicircum}-1}$

*Out[•]=*

0.348981

*In[•]:=* **gsl – gslET**

*Out[•]=*

0.25113

##### EB plots of VPD and Temperature across areoles

```
In[•]:= pvpd = ListPlot[VPDk, PlotStyle → clist〚State〛]
```

Out[•]=

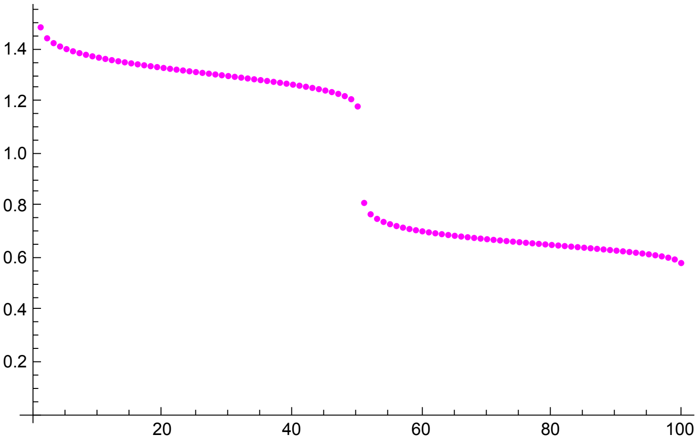


```
In[•]:= pTk = ListPlot[Tk - 273.15, PlotStyle → clist〚State〛]
```

Out[•]=

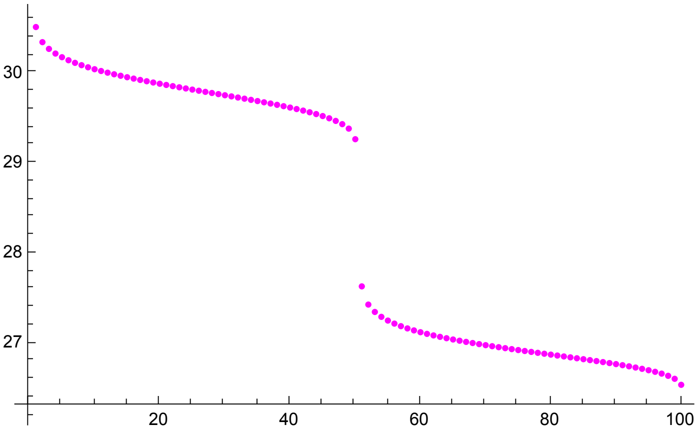


---

### Find Ohmic Equivalent terms as observed by gas exchange, or as corrected by giascref from prior experiment (O_Ref) or giascRef and walked up from CiL==CL (O_Cor).

### Note that nice to show that 1D average Ohmic framework holds for calculations that involve avg c co2

#### concentrations, homogenous conductances (giasc, gm) even if A non-homogenous?

#### That is, if ciu=cu-A/gsu is broken and ciu not equal to mean areole ciu Mciuk, does Mciavg=Mciuk-AkGT/3 giasc? Or, does InvFM(MAk)=Mcck=Mciuk-MAk(1/(3 giasc)+1/gm)? In Words: Does inverse model of mean A give a cc equal to the mean cc across all areoles, and is this equal to the mean ciu across all areoles expected from the drop in Co2 from mean A and true gias,c and gm?

```
In[•]:= AkGT = Total[Aktot];
        (* Gas ex measures total CO2 flux into leaf: for some experiments lower
           is net zero aso thia represents total CO2 into upper surface *)
```

##### Ohmic model ci,u based on observed upper surface GX inferences (AkGT, gsET)

```
In[•]:= Ocui = cu - 1.6 AkGT / gsET /. cu → calist⟦8⟧
Out[•]=
        0.000302322
```

##### Ohmic ci,l based on zero lower net flux

```
In[•]:= Ocli = clow ; (* Ohmic lower ci*)
```

##### Delta ci from Ohmic models

```
In[•]:= Odci = Ocui - Ocli; (*Ohmic delta ci through leaf*)
```

##### Find Ohmic gias in water units from Parkhurst model of ci with uptake from one surface

```
In[•]:= ORiasc = 2 Odci / AkGT (* Ohmic IAS Res to co2 based on Parkhurst idea that for
            homogeneous uptake through thickness avg co2 mol travels half distance *)
Out[•]=
        -2.74474
```

```
In[•]:= Ogiasc = 1 / ORiasc (* compare to giasc *)
Out[•]=
        -0.364333

In[•]:= ORias = ORiasc / 1.6 (* Ohmic IAS Res to H2O*)
Out[•]=
        -1.71547

In[•]:= Ogias = 1 / ORias (* Ohmic gias for water, compare to gias *)
Out[•]=
        -0.582932

In[•]:= Oavgci = Ocui - AkGT / (3 Ogiasc)
Out[•]=
        0.000321814
```

##### Ohmic average ci and cui computed using ‘true’ reference giasc

##### State 1 only: Set giascref value to current giasc

```
In[•]:= OgiascRef = If[State == 1, Ogiasc, OgiascRef] (* Set ref value for remaining sims *)
Out[•]=
        2.1664

In[•]:= OcuiCor = clow + AkGT / (2 OgiascRef)
           (* Ohmic upper ci 'corrected' for unsat with reference state Ogiasc *)
Out[•]=
        0.000336477

In[•]:= OavgciRef = Ocui - AkGT / (3 OgiascRef)
           (* Ohmic avg ci using a giascref measured in first state and assumed
             constant - but if mde this correction would also correct cui, as below *)
Out[•]=
        0.000299044

In[•]:= OavgciCor = OcuiCor - AkGT / (3 OgiascRef)
           (* Ohmic avg ci 'corrected' for unsat with reference state giasc *)
Out[•]=
        0.000333199
```

#### Areole (true) ci measures and aggregates (mean across areoles ))

```
In[•]:= ciukM = Total[ciUk] / Anum;

In[•]:= cilkM = Total[ciLk] / Anum;

In[•]:= McckM = Total[cckM] / Anum ; (* mean of cc's across areoles *)

In[•]:= McikM = Total[cikM] / Anum; (* mean of average ci's across areoles *)
```

```
In[•]:= dcikM = Total[dcik] / Anum; (* average dci across all areoles *)

In[•]:= Mgmk = AkGT / (McikM - McckM)
Out[•]=
        0.2

In[•]:= Mgiasck = AkGT / (3 (ciukM - McikM))
Out[•]=
        1.57031

In[•]:= MgmkErr = (gm - Mgmk) / gm;
        MgiasckErr = (giasc - Mgiasck) / giasc;
```

##### Inverse modeling of Ohmic avg ci, ciu, cc from true FM fed A averaged across leaf surface and true gm, giasc compared to areole mean quantities:<br>Expected to hold for all sims (Check) as products of areole specific properties with constants (gm, giasc) should be well-behaved.

```
In[•]:= MccAv = cc /. FindRoot[AkGT == Av, {cc, McckM}]
Out[•]=
        0.000175305

In[•]:= MciAv = MccAv + AkGT / gm
Out[•]=
        0.000281829

In[•]:= MciAVErr = 100 (McikM - MciAv) / McikM
Out[•]=
        0.861151

In[•]:= MciuAv = MciAv + AkGT / (3 giasc)
Out[•]=
        0.000286352

In[•]:= MciuAvErr = 100 (ciukM - MciuAv) / ciukM
Out[•]=
        0.847665
```

##### Ohmic gm inference based on current observed gias,c AkGT and inverted FM to get Ohmic cc (MccAv)

```
In[•]:= Ogm = AkGT / (Oavgci - MccAv) (* Allows giasc to change in reponse to info about
           dci from zero net lower flux and so absorb error: expect compensates *)
Out[•]=
        0.145417
```

#### Ohmic gm from Ocui and gias,c corrected back to ref state

```
In[●]:= OgmRef = AkGT / (OavgciRef – MccAv) (* using ref state from
           first run should lead to large errors as distribution changes *)
Out[●]=
        0.172176
```

#### Ohmic gm from cui walked up from cL and gias,c corrected back to ref state

```
In[●]:= OgmCor = AkGT / (OavgciCor – MccAv)
Out[●]=
        0.134931
```

#### Ohmic errors relative to true areole means: This comparison is valid if areole means behave well above

```
In[●]:= ciAvgRefErr = 100 (MciAv – OavgciRef) / MciAv
           (* Percent error of average ci walked down from Ociu and ref giasc *)
Out[●]=
        –6.10807

In[●]:= ciAvgCorErr = 100 (MciAv – OavgciCor) / MciAv
           (* Percent error of average ci walked down from OciuCor and ref giasc *)
Out[●]=
        –18.2272

In[●]:= ciUErr =  100 (ciukM – Ocui) / ciukM
           (* Percent error of upper ci calculated gas ex vs true areole mean value *)
Out[●]=
        –4.68211

In[●]:= ciLErr = 100 (cilkM – Ocli) / cilkM
Out[●]=
        –17.5677

In[●]:= ciUCorErr =
         100 (ciukM – OcuiCor) / ciukM (* Error in ciu walked up from clow with giascref *)
Out[●]=
        –16.5088
```

```
In[•]:= gsuErr = 100 (gsu - (1.6 AkGT / (cu - MciuAv))) / gsu /.
          cu → calist〚8〛 (* Percent error in gsu relative to value that gives correct
            Fm expected value in OHmic calculation: gsu is true average for surface,
           but as it is variable at areole level and A is too so the ratio of the
            averages misbehaves. Suppressing as not sure makes sense to show? *)
Out[•]=
        50.019

In[•]:= gsErr = 100 (gsET - gsu) / gsu (* Error in apparent gsET vs true gsu *)
Out[•]=
        -41.8473

In[•]:= gsuCorErr =
         100 (gsu - (1.6 AkGT / (cu - OcuiCor))) / gsu /. cu → calist〚8〛 (*error in inferenece
            of gsu based on correcting from lower surface with ref giasc *)
Out[•]=
        10.5794

In[•]:= NOdci = Odci / dcikM (* cui-clow relative to true mean areole dci *)
Out[•]=
        -4.31011

In[•]:= OgmErr = 100 (gm - Ogm) / gm
Out[•]=
        27.2915

In[•]:= OgmRefErr = 100 (gm - OgmRef) / gm
Out[•]=
        13.9118

In[•]:= OgmCorErr = 100 (gm - OgmCor) / gm
Out[•]=
        32.5343

In[•]:= OgiascErr = 100 (giasc - Ogiasc) / giasc;
```

#### Plot A/ci results

```
In[•]:= fmcc = 10^-6 Table[10 i, {i, 1, 40}];

In[•]:= fmA = Av /. cc → fmcc;

In[•]:= fmAcc = Transpose[{fmcc, fmA}];
        fmAccP = ListPlot[fmAcc, PlotStyle → Black, Joined → True];
        (* True Farquhar model A/ci relation at areole scale *)

In[•]:= OciavgP = ListPlot[{{Oavgci, AkGT}}, PlotStyle → Purple]; (* find avg ci
         from PM and walking down from ciu using giasc from current state *)
```

```
In[•]:= OciavgPref = ListPlot[{{OavgciRef, AkGT}}, PlotStyle → Red];
        (* find avg ci from PM and walking down from ciu using
         a giascref from ref state and assuming does not change. *)

In[•]:= OavgciPCor = ListPlot[{{OavgciCor, AkGT}}, PlotStyle → Magenta];

In[•]:= OcuiCorP = ListPlot[{{OcuiCor, AkGT}}, PlotStyle → Orange];
        (* find ciu from PM and walking up from cil using giasc,ref from ref state. *)

In[•]:= OcuiP = ListPlot[{{Ocui, AkGT}}, PlotStyle → Blue]; (* gas x cui *)

In[•]:= McckMP = ListPlot[{{McckM, AkGT}}, PlotStyle → Green];
        (* Measured A vs actual mean areole average ci*)

In[•]:= MccAvP = ListPlot[{{MccAv, AkGT}}, PlotStyle → Black];
        (* Measured A vs FM Av inverse ci*)

In[•]:= Show[MccAvP, McckMP]
```

Out[•]=

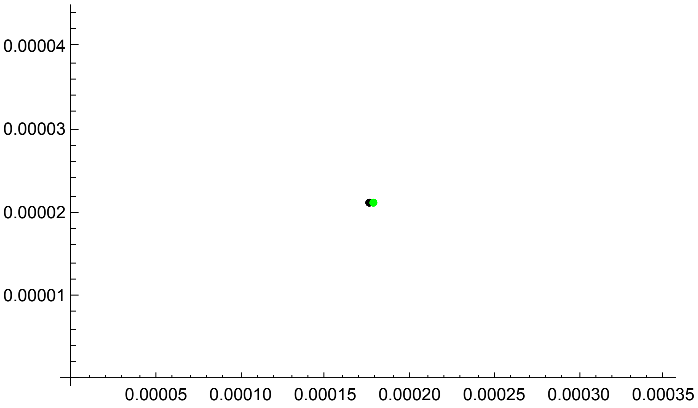



```
In[•]:= Show[fmAccP, OciavgP, OciavgPref, OcuiCorP, OcuiP, OavgciPCor, MccAvP]
```

Out[•]=

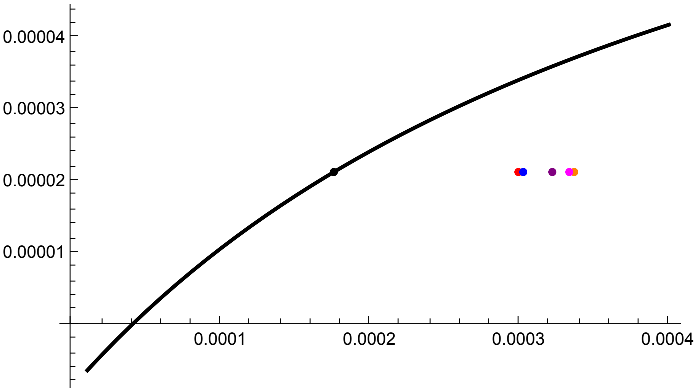

#### Scaled A/ci curves at areole scale: ‘acik’ is areole avg ci and A from solution so should follow FM; aciUk is ciU vs sum of upper and lower fluxes (should be equal to Aksol) but will show deviation from FM to extent lower fluxes non-zero.

```
In[•]:= Acik = Transpose[{10^6 cikM, 10^6 Aksol}];
        AciUk = Transpose[{10^6 ciUk, 10^6 Anum Aktot}];
        AUciUk = Transpose[{10^6 ciUk, 10^6 Anum AUksol}];

In[•]:= AcikP = ListPlot[Acik, PlotStyle → {Red, Thick}];

In[•]:= AciUkP = ListPlot[AciUk, PlotStyle → {Blue, Thick}];

In[•]:= AUciUkP = ListPlot[AUciUk,  PlotStyle → {Magenta, Thick}];

In[•]:= scfmAci = Transpose[{10^6 fmcc, 10^6 fmA}];
        scfmAciP = ListPlot[scfmAci, PlotStyle → {Black, Thick}, Joined → True];
        (* True Farquhar model A/ci relation at areole scale *)

In[•]:= scOciavgPref = ListPlot[{{10^6 OavgciRef, 10^6 AkGT}},
           PlotStyle → Red, PlotMarkers → "OpenMarkers"]; (* find avg ci
         from PM and walking down from ciu using a giasc from ref state  *)

In[•]:= scOcuiP = ListPlot[{{10^6 Ocui, 10^6 AkGT}},
           PlotStyle → Blue, PlotMarkers → "OpenMarkers"]; (* gas x cui *)
```

*In[•]:=*

```
Show[scfmAciP, AUciUkP, AciUkP, AcikP, scOcuiP,
 scOciavgPref, PlotRange → All, AxesOrigin → {0, 0},
 AxesStyle → Directive[Black, 28], ImageSize → 600, AspectRatio → 1]
```

*Out[•]=*

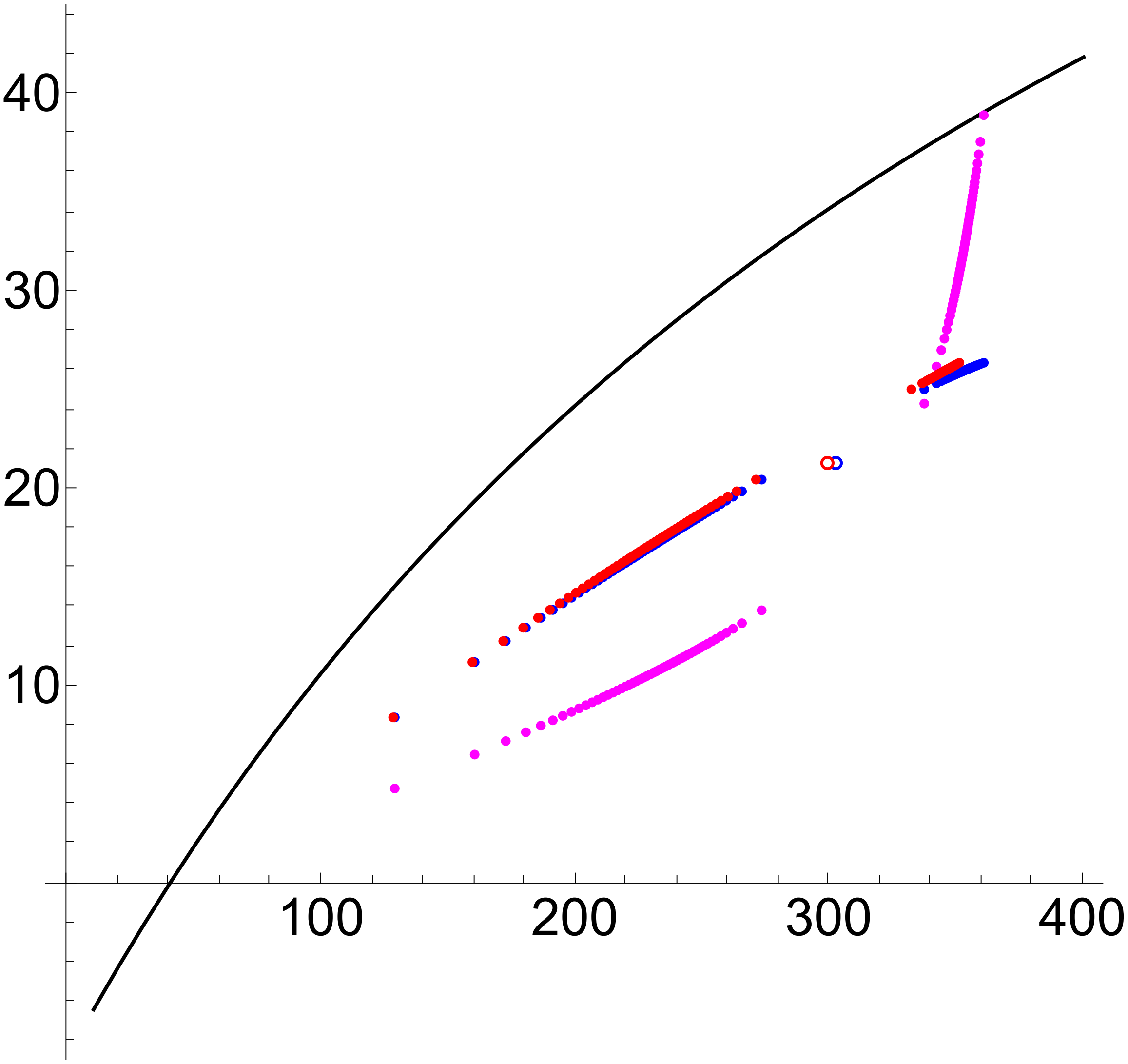



#### Build A Oci_avg curve from all solutions

*In[•]:=*

```
sol〚1〛;
```

*In[•]:=*

```
AllOcui = Table[0, Length[calist]];
AllOavgci = Table[0, Length[calist]];
AllAkGT = Table[0, Length[calist]];
```

*In[•]:=*

```
Do[ca = calist〚j〛;
 Aksol = Ak /. sol〚j〛 /. cu → calist〚j〛;
 fcsol = fc /. sol〚j〛 /. cu → calist〚j〛;
 ciUk = fcsol /. z → 0 /. cu → calist〚j〛;
 ciLk = fcsol /. z → L /. cu → calist〚j〛;
 clow = cl /. sol〚j〛 /. cu → calist〚j〛;
 AkGT = Total[Aksol] / Anum;
 Ocui = cu - 1.6 AkGT / gsET (* Ohmic upper ci*) /. cu → calist〚j〛;
 Oavgci = Ocui - AkGT / (3 Ogiasc);
 AllOcui〚j〛 = Ocui;
 AllOavgci〚j〛 = Oavgci;
 AllAkGT〚j〛 = AkGT;
 OAciu = Transpose[{AllOcui, AllAkGT}];
 OAciavg = Transpose[{AllOavgci, AllAkGT}], {j, 1, Length[calist]}]
```

*In[•]:=*

```
OAciavgP = ListPlot[OAciavg, PlotStyle → Red, Joined → True];
(* State 1 ref curve avg ci PM model and gasx cui *)
OAciuP = ListPlot[OAciu, PlotStyle → Blue, Joined → True];
(* State 1 ref curve gasx cui *)
```

Black line is Farquhar model and areole scale true relation, Red is gas ex A/ci based on Ohmic ci_avg using Ogiasc, Blue is Ohmic A/ciu.

*In[•]:=*

```
Show[OAciuP, fmAccP, OAciavgP, PlotRange → All]
```

*Out[•]=*

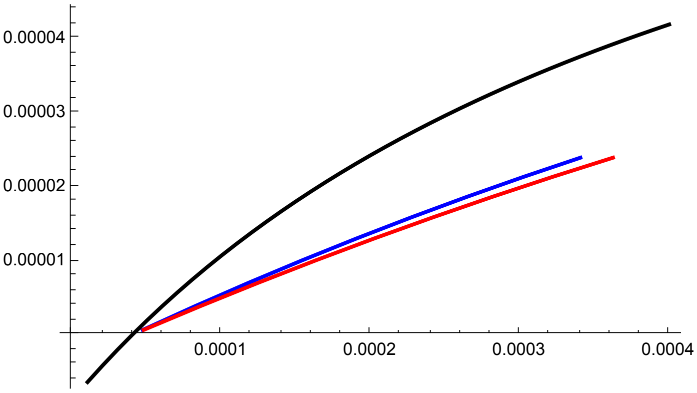


*In[•]:=*

```
Egs = gsu;
```

#### Accumulate Plots: avgciAciP and ciAciP are state 1 ref curves

In[•]:=

```
ToExpression["OAciavgP" <> ToString[Evaluate[State]] <> " = OAciavgP "];
(* Aci curve from state of choice RED *)
ToExpression["OAciuP" <> ToString[Evaluate[State]] <> " = OAciuP "];
(* Aciu curve from state of choice BLUE *)
ToExpression["fmAccP" <> ToString[Evaluate[State]] <> " = fmAccP "];
(* Aci curve Farquhar model for kth areole ci, BLACK *)
ToExpression["OciavgPref" <> ToString[Evaluate[State]] <> " = OciavgPref "];
(* Point data: A vs Ohmic(gas ex) avg ci calculated by Parkhurst
   model from Ocui and assuming giascref from state 1, RED *)
ToExpression["OciavgP" <> ToString[Evaluate[State]] <> " = OciavgP "];
(*Point data: A vs  Ohmic (gas ex) avg ci calculated
   by Parkhurst model all current state measurements, PURPLE *)
ToExpression["OavgciPCor" <> ToString[Evaluate[State]] <> " = OavgciPCor "];
(* Point data: A vs Ohmic(gas ex) avg ci calculated by Parkhurst
   model from OcuiCor and  giascref from state 1, MAGENTA *)
ToExpression["OcuiCorP" <> ToString[Evaluate[State]] <> " = OcuiCorP "]; (* Point
 data: A vs Ohmic (gas ex) upper  ci from giasc walking up from clow, Orange *)
ToExpression["OcuiP" <> ToString[Evaluate[State]] <> " = OcuiP "];
(*Point data: A vs  Ohmic (gas ex) upper  ci, BLUE *)
ToExpression["McckMP" <> ToString[Evaluate[State]] <> " = McckMP "];
(*Point data: A vs true mean areole avg ci, GREEN *)
ToExpression["MccAvP" <> ToString[Evaluate[State]] <> " = MccAvP "];
(*Point data: A vs FM Av inverse ci, BLACK *)
ToExpression["p" <> ToString[Evaluate[State]] <> " = p "];
(* Upper pdf distribution gs *)
ToExpression["pd" <> ToString[Evaluate[State]] <> " = pd "];
(* Lower pdf distribution gs *)
ToExpression["pu" <> ToString[Evaluate[State]] <> " = pu "];
(* Upper areole distribution gs *)
ToExpression["pl" <> ToString[Evaluate[State]] <> " = pl "];
(* Lower areole distribution gs *)
ToExpression["pT" <> ToString[Evaluate[State]] <> " = pT "];
(* Total areole distribution added in parallel gs
 for water loss CO2 gain  and not for inert gas transit *)
ToExpression["pvpd" <> ToString[Evaluate[State]] <> " = pvpd "];
ToExpression["pTk" <> ToString[Evaluate[State]] <> " = pTk "];
```

#### Accumulate Data

*In[●]:=*

```
ToExpression["gmd"<>ToString[Evaluate[State]]<>" = gmd "];
ToExpression["γtd"<>ToString[Evaluate[State]]<>" = γtd "];
ToExpression["Ogias"<>ToString[Evaluate[State]]<>" = Ogias "];
ToExpression["Ogiasc"<>ToString[Evaluate[State]]<>" = Ogiasc "];
ToExpression["OgiascErr"<>ToString[Evaluate[State]]<>" = OgiascErr "];
ToExpression["Odci"<>ToString[Evaluate[State]]<>" = Odci "];
ToExpression["gst"<>ToString[Evaluate[State]]<>" = gst "];
ToExpression["AkGT"<>ToString[Evaluate[State]]<>" = AkGT "];
ToExpression["Egs"<>ToString[Evaluate[State]]<>" = Egs "];
ToExpression["LFA"<>ToString[Evaluate[State]]<>" = LFA "];
ToExpression["LFAErr"<>ToString[Evaluate[State]]<>" = LFAErr "];
ToExpression["ciAvgRefErr"<>ToString[Evaluate[State]]<>" = ciAvgRefErr "];
ToExpression["ciAvgCorErr"<>ToString[Evaluate[State]]<>" = ciAvgCorErr "];
ToExpression["ciUErr"<>ToString[Evaluate[State]]<>" = ciUErr "];
ToExpression["ciLErr"<>ToString[Evaluate[State]]<>" = ciLErr "];
ToExpression["ciUCorErr"<>ToString[Evaluate[State]]<>" = ciUCorErr "];
ToExpression["gsuErr"<>ToString[Evaluate[State]]<>" = gsuErr "];
ToExpression["gsuCorErr"<>ToString[Evaluate[State]]<>" = gsuCorErr "];
ToExpression["NRMSEU"<>ToString[Evaluate[State]]<>" = NRMSEU "];
ToExpression["NRMSEL"<>ToString[Evaluate[State]]<>" = NRMSEL "];
ToExpression["RMSEU"<>ToString[Evaluate[State]]<>" = RMSEU "];
ToExpression["RMSEL"<>ToString[Evaluate[State]]<>" = RMSEL "];
ToExpression["NOdci"<>ToString[Evaluate[State]]<>" = NOdci "];
ToExpression["OgmErr"<>ToString[Evaluate[State]]<>" = OgmErr "];
ToExpression["OgmRefErr"<>ToString[Evaluate[State]]<>" = OgmRefErr "];
ToExpression["OgmCorErr"<>ToString[Evaluate[State]]<>" = OgmCorErr"];
ToExpression["MgmkErr"<>ToString[Evaluate[State]]<>" = MgmkErr "];
ToExpression["MgiasckErr"<>ToString[Evaluate[State]]<>" = MgiasckErr"];
ToExpression["gsET"<>ToString[Evaluate[State]]<>" = gsET "];
ToExpression["VPDM"<>ToString[Evaluate[State]]<>" = VPDM "];
ToExpression["gsETErr"<>ToString[Evaluate[State]]<>" = gsETErr"];
ToExpression["gsErr"<>ToString[Evaluate[State]]<>" = gsErr"];
```

### Results

*In[●]:=*

```
gmt = {gmd1, gmd2, gmd3, gmd4, gmd5, gmd6} (* ohmic gias as ob in gasx =
  true total from inert gas exp – true avg upper and lower gs added in series *)
```

*Out[●]=*

```
{2.37903, 2.32389, 2.1741, 1.97988, 1.71483, 1.46457}
```

```
In[•]:= Ogiast = {Ogias1, Ogias2, Ogias3, Ogias4, Ogias5, Ogias6}
         (* Ohmic estimates of gias from est ciu, cil assuming saturation *)
Out[•]=
        {3.46624, 4.28156, 17.1495, -5.20185, -1.44911, -0.582932}
```

```
In[•]:= Ogiasct = {Ogiasc1, Ogiasc2, Ogiasc3, Ogiasc4, Ogiasc5, Ogiasc6}
         (* Ohmic estimates of gias from est ciu, cil assuming saturation *)
Out[•]=
        {2.1664, 2.67597, 10.7184, -3.25116, -0.905696, -0.364333}
```

```
In[•]:= γtt = {γtd1, γtd2, γtd3, γtd4, γtd5, γtd6}
         (* total g for inert gas across leaf water units *)
Out[•]=
        {0.266409, 0.265748, 0.264096, 0.260678, 0.255328, 0.249034}
```

```
In[•]:= gstt = {gst1, gst2, gst3, gst4, gst5, gst6} (* total g for surfaces
          added in series as for calculating gmd from γtd seen by inert gas *)
Out[•]=
        {0.300004, 0.300062, 0.300613, 0.300204, 0.299996, 0.300055}
```

```
In[•]:= Odcit = {Odci1, Odci2, Odci3, Odci4, Odci5, Odci6}
         (* Ohmic ci from gas exchange with saturation and cil=cl *)
```

Out[•]=

$\{5.68579 \times 10^{-6}, 4.58735 \times 10^{-6}, 1.132 \times 10^{-6},$
$-3.67796 \times 10^{-6}, -0.0000128155, -0.0000292382\}$

```
In[•]:= AkGTt = {AkGT1, AkGT2, AkGT3, AkGT4, AkGT5, AkGT6}
         (* Total of all areole k photosynthesis from FM(mean ci of kth areole)*)
Out[•]=
        {0.000027552, 0.0000274605, 0.0000271494, 0.0000267683, 0.0000260043, 0.0000238918}
```

```
In[•]:= Egst = {Egs1, Egs2, Egs3, Egs4, Egs5, Egs6}
         (* gsu for E in upper cuvette, used to predict ciu from A, cu *)
Out[•]=
        {0.600007, 0.600124, 0.601226, 0.600409, 0.599991, 0.600111}
```

```
In[•]:= LFAt = {LFA1, LFA2, LFA3, LFA4, LFA5, LFA6}
         (* Total magnitude of lower leaf fluxes that net to zero,
         so twice the gross in or out*)
Out[•]=
        {1.96473, 2.36391, 3.35575, 4.71838, 6.05225, 6.24939}
```

```
In[•]:= LFAErrt = {LFAErr1, LFAErr2, LFAErr3, LFAErr4, LFAErr5, LFAErr6}
         (* Total magnitude of lower leaf fluxes that net to zero,
         so twice the gross in or out*)
Out[•]=
        {7.97521, 9.62848, 13.8288, 19.7296, 26.0716, 29.3331}
```

*In[•]:=*

```
ciAvgRefErrt = {ciAvgRefErr1, ciAvgRefErr2,
  ciAvgRefErr3, ciAvgRefErr4, ciAvgRefErr5, ciAvgRefErr6}
  (* Percent error of average ci calculated from Ocui and ref giasc versus MciAv=
  inverse Fmodel(AkGT), normalized: (ci-true ci)/true ci *)
```

*Out[•]=*

```
{-0.419366, -0.465277, -0.752303, -0.814165, -1.20885, -6.10807}
```

*In[•]:=*

```
ciAvgCorErrt = {ciAvgCorErr1, ciAvgCorErr2,
  ciAvgCorErr3, ciAvgCorErr4, ciAvgCorErr5, ciAvgCorErr6}
  (* Percent error of average ci calculated from Ocui and ref giasc versus MciAv=
  inverse Fmodel(AkGT), normalized: (ci-true ci)/true ci *)
```

*Out[•]=*

```
{-0.419366, -0.796886, -2.14236, -3.71862, -7.12531, -18.2272}
```

*In[•]:=*

```
ciUErrt = {ciUErr1, ciUErr2, ciUErr3, ciUErr4, ciUErr5, ciUErr6}
 (* Percent error of Ohmic upper ci versus true areole avg,
 (true-apparent)/true *)
```

*Out[•]=*

```
{0.0382731, 0.00778486, -0.208092, -0.223233, -0.506423, -4.68211}
```

*In[•]:=*

```
ciLErrt = {ciLErr1, ciLErr2, ciLErr3, ciLErr4, ciLErr5, ciLErr6}
 (* Percent error of Ohmic upper ci versus true areole avg,
 (true-apparent)/true *)
```

*Out[•]=*

```
{-0.626968, -0.992364, -2.279, -3.81827, -7.13367, -17.5677}
```

*In[•]:=*

```
ciUCorErrt =
 {ciUCorErr1, ciUCorErr2, ciUCorErr3, ciUCorErr4, ciUCorErr5, ciUCorErr6}
 (* Percent error of Ohmic upper ci versus true areole average,
 (true-apparent)/true *)
```

*Out[•]=*

```
{0.0382731, -0.318493, -1.57488, -3.07776, -6.31508, -16.5088}
```

*In[•]:=*

```
gsuErrt = {gsuErr1, gsuErr2, gsuErr3, gsuErr4, gsuErr5, gsuErr6}
 (* Percent error in gsu if corrected to value expected from MciAv and AkGT,
 (true-apparent)/true.*)
```

*Out[•]=*

```
{3.70691, 5.68351, 11.9907, 18.5586, 29.5795, 50.019}
```

*In[•]:=*

```
gsuCorErrt =
 {gsuCorErr1, gsuCorErr2, gsuCorErr3, gsuCorErr4, gsuCorErr5, gsuCorErr6}
 (* Percent error in gsu if corrected to value expected from MciAv and AkGT,
 (true-apparent)/true.*)
```

*Out[•]=*

```
{3.80484, 4.08166, 4.90177, 6.10501, 8.12149, 10.5794}
```

*In[•]:=*

```
NRMSEUT = {NRMSEU1, NRMSEU2, NRMSEU3, NRMSEU4, NRMSEU5, NRMSEU6}
NRMSELT = {NRMSEL1, NRMSEL2, NRMSEL3, NRMSEL4, NRMSEL5, NRMSEL6}
```

*Out[•]=*

```
{0.249599, 0.299723, 0.413324, 0.542222, 0.709298, 0.866325}
```

*Out[•]=*

```
{0.249599, 0.299723, 0.413324, 0.542222, 0.709298, 0.866325}
```

*In[•]:=*

```
RMSEUT = {RMSEU1, RMSEU2, RMSEU3, RMSEU4, RMSEU5, RMSEU6}
RMSELT = {RMSEL1, RMSEL2, RMSEL3, RMSEL4, RMSEL5, RMSEL6}
```

*Out[•]=*

```
{0.149761, 0.179871, 0.248501, 0.325555, 0.425572, 0.519891}
```

*Out[•]=*

```
{0.149761, 0.179871, 0.248501, 0.325555, 0.425572, 0.519891}
```

*In[•]:=*

```
NOdcit = {NOdci1, NOdci2, NOdci3, NOdci4, NOdci5, NOdci6}
```

*Out[•]=*

```
{0.724848, 0.586819, 0.146506, -0.483001, -1.73382, -4.31011}
```

*In[•]:=*

```
OgmErrt = {OgmErr1, OgmErr2, OgmErr3, OgmErr4, OgmErr5, OgmErr6}
```

*Out[•]=*

```
{1.09953, 1.78679, 4.25909, 6.78944, 12.0006, 27.2915}
```

*In[•]:=*

```
OgmRefErrt =
 {OgmRefErr1, OgmRefErr2, OgmRefErr3, OgmRefErr4, OgmRefErr5, OgmRefErr6}
```

*Out[•]=*

```
{1.09953, 1.21827, 1.95429, 2.11062, 3.0999, 13.9118}
```

*In[•]:=*

```
OgmCorErrt =
 {OgmCorErr1, OgmCorErr2, OgmCorErr3, OgmCorErr4, OgmCorErr5, OgmCorErr6}
```

*Out[•]=*

```
{1.09953, 2.06859, 5.37133, 8.96504, 15.8647, 32.5343}
```

*In[•]:=*

```
OgiascErrt =
 {OgiascErr1, OgiascErr2, OgiascErr3, OgiascErr4, OgiascErr5, OgiascErr6}
```

*Out[•]=*

```
{-37.9599, -70.4102, -582.566, 307.039, 157.676, 123.201}
```

*In[•]:=*

```
MgmkErrt = {MgmkErr1, MgmkErr2, MgmkErr3, MgmkErr4, MgmkErr5, MgmkErr6}
```

*Out[•]=*

$\{-6.93889 \times 10^{-16}, -4.16334 \times 10^{-16}, -5.55112 \times 10^{-16},$
$-5.55112 \times 10^{-16}, -1.38778 \times 10^{-15}, -5.55112 \times 10^{-16}\}$

*In[•]:=*

```
MgiasckErrt =
 {MgiasckErr1, MgiasckErr2, MgiasckErr3, MgiasckErr4, MgiasckErr5, MgiasckErr6}
```

*Out[•]=*

$\{1.15949 \times 10^{-14}, -1.17363 \times 10^{-14}, -1.30089 \times 10^{-14},$
$-1.11707 \times 10^{-14}, -5.51466 \times 10^{-15}, -2.12102 \times 10^{-15}\}$

*In[•]:=*

```
gsETt = {gsET1, gsET2, gsET3, gsET4, gsET5, gsET6}
 (* gs form  for E/dXM in upper cuvette, used to predict ciu from A, cu *)
```

*Out[•]=*

```
{0.577178, 0.566669, 0.536454, 0.496477, 0.434159, 0.348981}
```

*In[•]:=*

```
gsErrt = {gsErr1, gsErr2, gsErr3, gsErr4, gsErr5, gsErr6}
 (* Percent error in gsu if corrected to value expected from MciAv and AkGT,
 (true-apparent)/true.*)
```

*Out[•]=*

```
{-3.80484, -5.57468, -10.7733, -17.3102, -27.6391, -41.8473}
```

*In[•]:=*

```
VPDMt = {VPDM1, VPDM2, VPDM3, VPDM4, VPDM5, VPDM6}
```

*Out[•]=*

```
{0.834751, 0.840343, 0.857183, 0.881048, 0.923029, 0.993038}
```

#### Data plots

*In[•]:=*

```
pɤ = ListPlot[Transpose[{NRMSEUT, 1 / ɤtt}], PlotStyle → Black, PlotRange → All];
(* Total true R for whole leaf inert gas *)
```

*In[•]:=*

```
pgs = ListPlot[Transpose[{NRMSEUT, 1 / gstt}], PlotStyle → Blue, PlotRange → All];
(* Ohmic Rs upper and lower added in series *)
```

*In[•]:=*

```
pgm = ListPlot[Transpose[{NRMSEUT, 1 / gmt}], PlotStyle → Green];
(* Diff of total minus sum of surfaces gives ohmic est of Rgias *)
```

*In[•]:=*

```
pOgias =
  ListPlot[Transpose[{NRMSEUT, Ogiast / gias}], PlotStyle → Red, Joined → True];
(* gias is ɤm true water ias conductance *)
```

#### Distributions

*In[•]:=*

```
Show[p1, p2, p3, p4, p5, p6, pd6, pd2, pd3, pd4, pd5, pd1, PlotRange → All,
 AxesStyle → Directive[Black, 28], PlotStyle → {Thick}, AspectRatio → 1]
```

*Out[•]=*

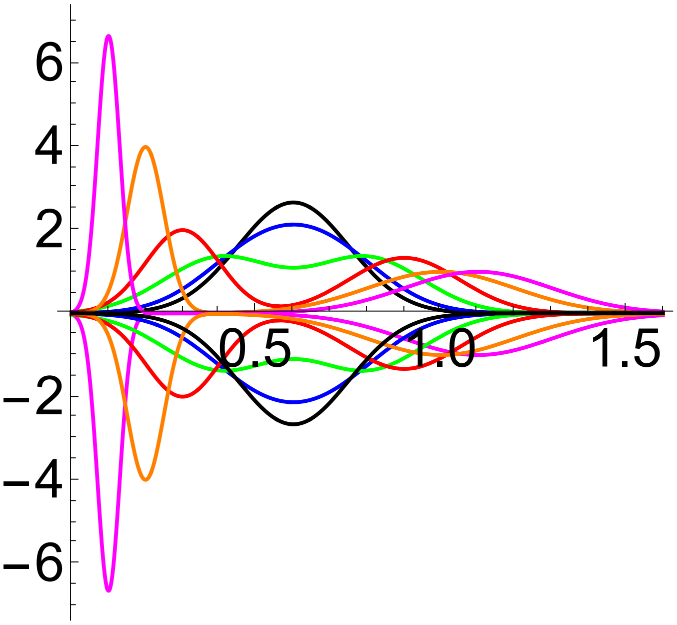

*In[•]:=*

```
Show[pu1, pu2, pu3, pu4, pu5, pu6, AxesStyle → Directive[Black, 18], PlotRange → All]
Show[pl6, pl2, pl3, pl4, pl5, pl1, AxesStyle → Directive[Black, 18], PlotRange → All]
Show[pT1, pT2, pT3, pT4, pT5, pT6, AxesStyle → Directive[Black, 18],
 PlotRange → {{0, 100}, {0, 2}}, AxesOrigin → {0, 0}]
```

*Out[•]=*

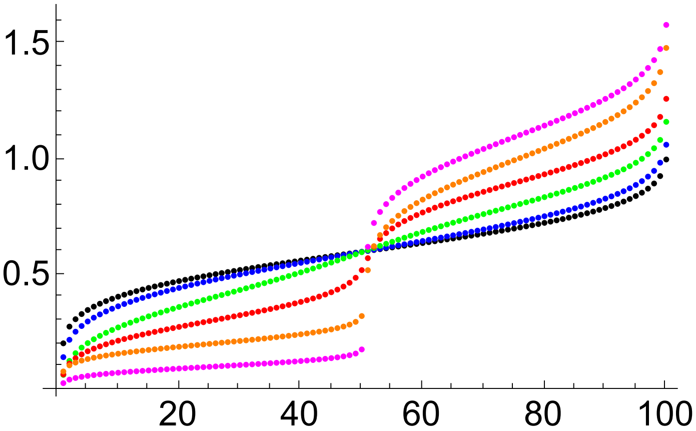


*Out[•]=*

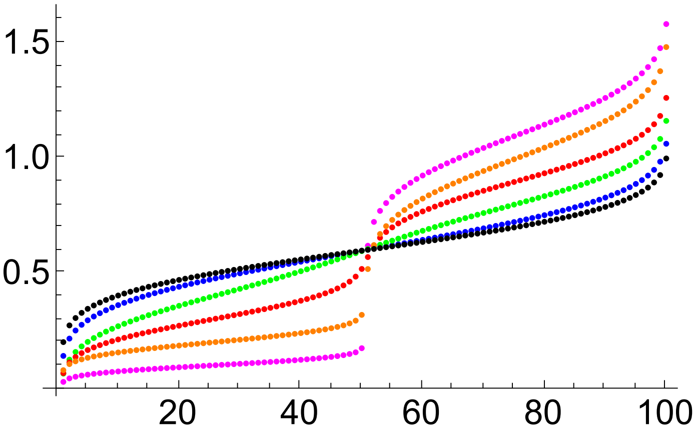


*Out[•]=*

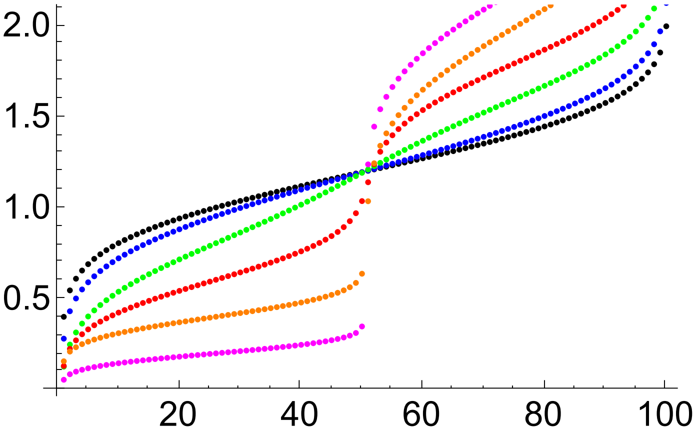

*In[•]:=*

```
Show[pvpd6, pvpd2, pvpd3, pvpd4, pvpd5, pvpd1,
 AxesStyle → Directive[Black, 18], PlotRange → All]
```

*Out[•]=*

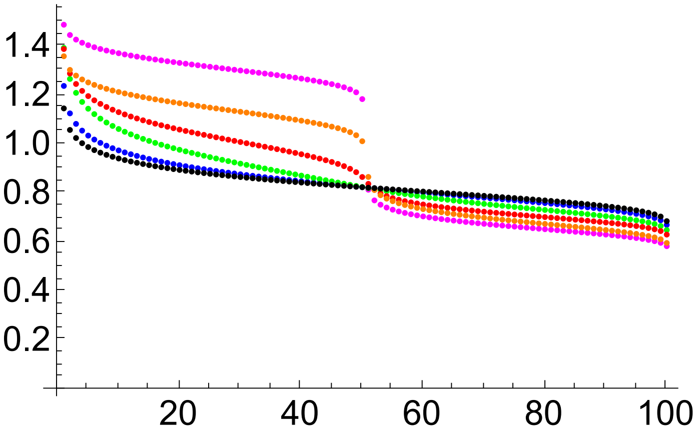


*In[•]:=*

```
Show[pTk6, pTk2, pTk3, pTk4, pTk5, pTk1,
 AxesStyle → Directive[Black, 18], PlotRange → All]
```

*Out[•]=*

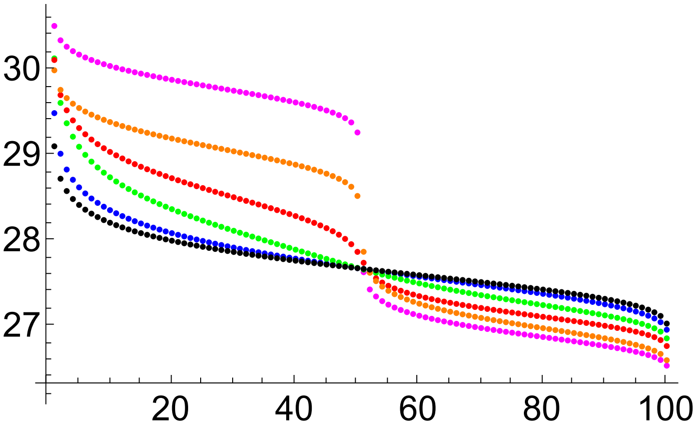

#### A/ci plots

*In[●]:=*

```
Show[fmAccP1, OAciavgP1, OciavgPref1, OciavgPref2, OciavgPref3, OciavgPref4,
 OciavgPref5, OciavgPref6, PlotRange → {{.00032, .00035}, {.000021, .000027}},
 AxesOrigin → {.00032, .000021},  AxesStyle → Directive[Black, 28],
 PlotStyle → {Black, Thick}, ImageSize → 800, AspectRatio → 2 / 3 ]
```

*Out[●]=*

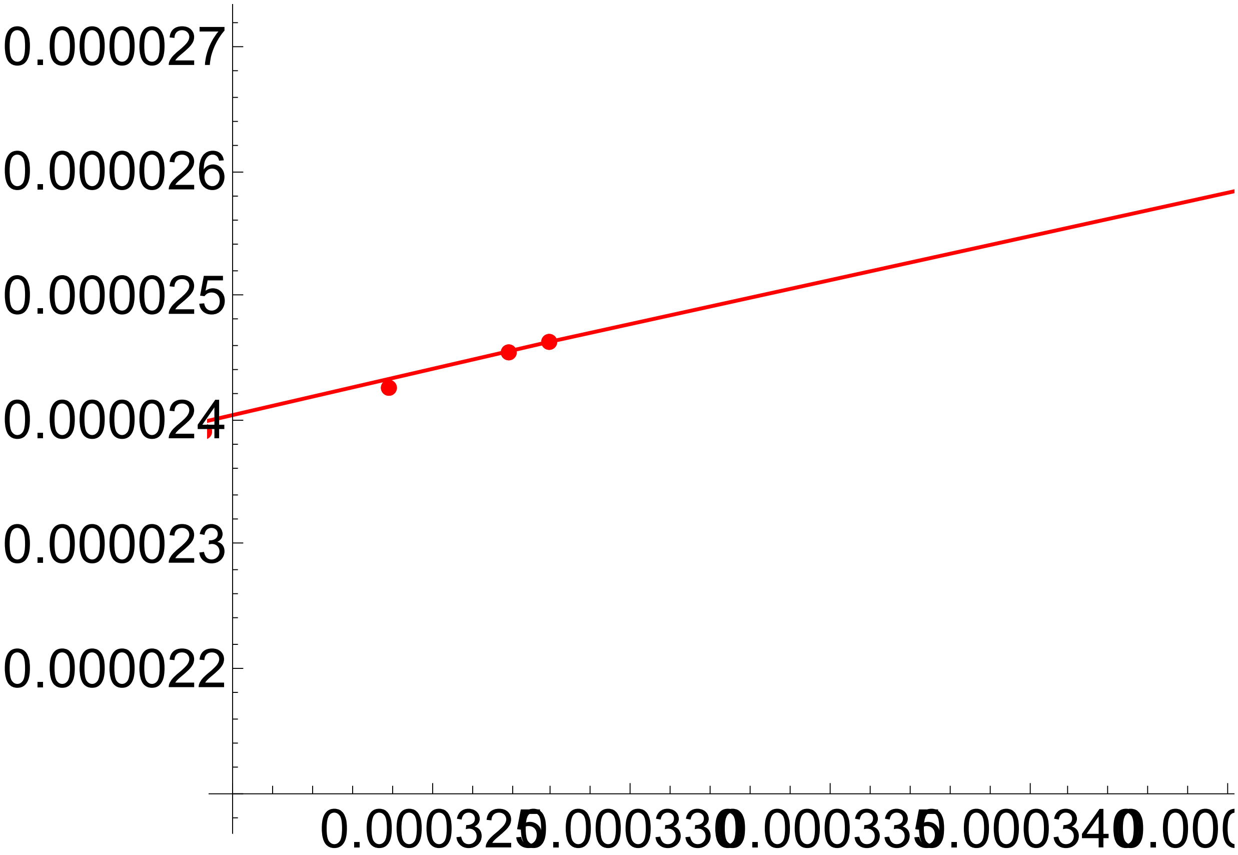

*In[•]:=*

```
Show[fmAccP1, OAciuP1, OcuiP1, OcuiP2, OcuiP3, OcuiP4, OcuiP5,
 OcuiP6, PlotRange → {{.00030, .00035}, {.00002, .0000255}},
 AxesOrigin → {.00030, .000020}, AxesStyle → Directive[Black, 28],
 PlotStyle → {Black, Thick}, ImageSize → 800, AspectRatio → 2 / 3]
```

*Out[•]=*

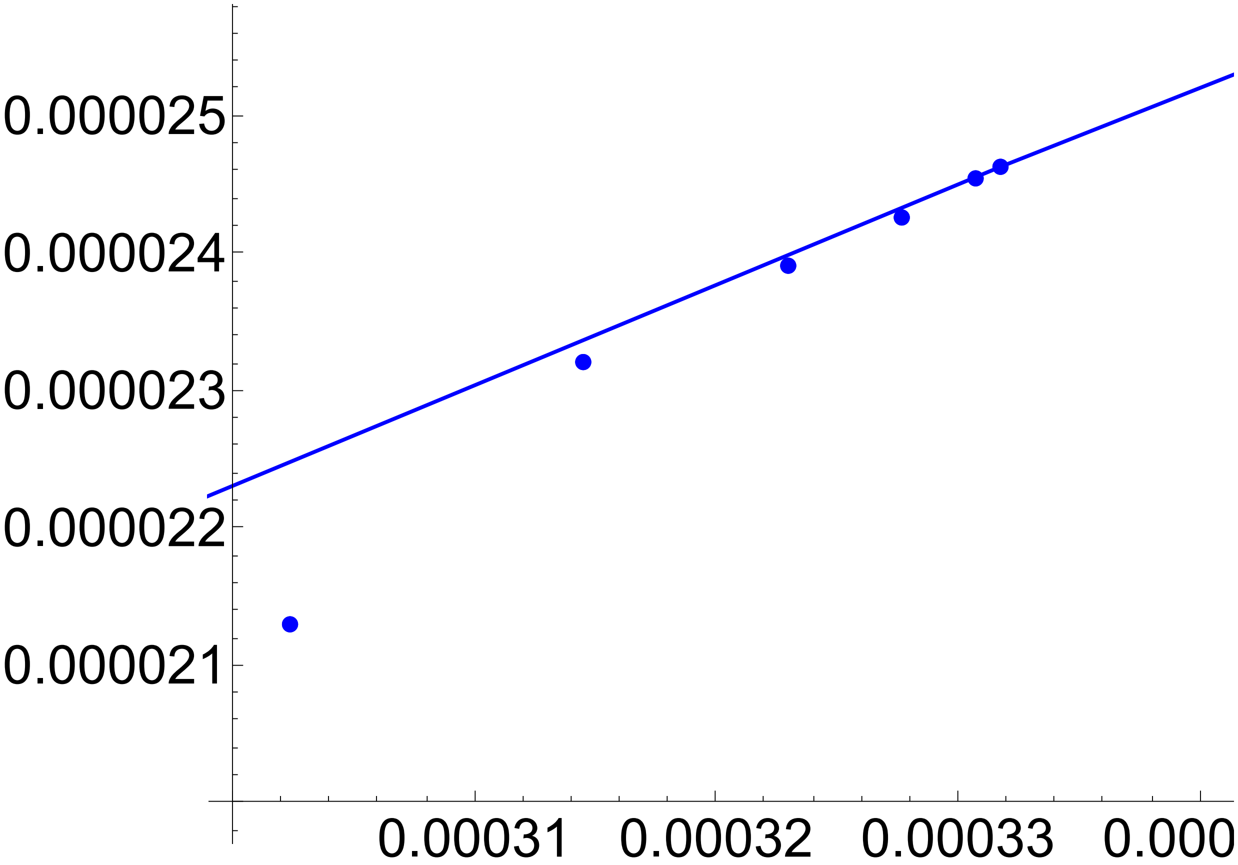

*In[•]:=*

```
Show[scfmAciP, AUciUkP, AciUkP, AcikP, scOcuiP, scOciavgPref,
 PlotRange → {{210, 350}, {0, 40}}, AxesOrigin → {210, 0},
 AxesStyle → Directive[Black, 28], ImageSize → 600, AspectRatio → 1]
```

*Out[•]=*

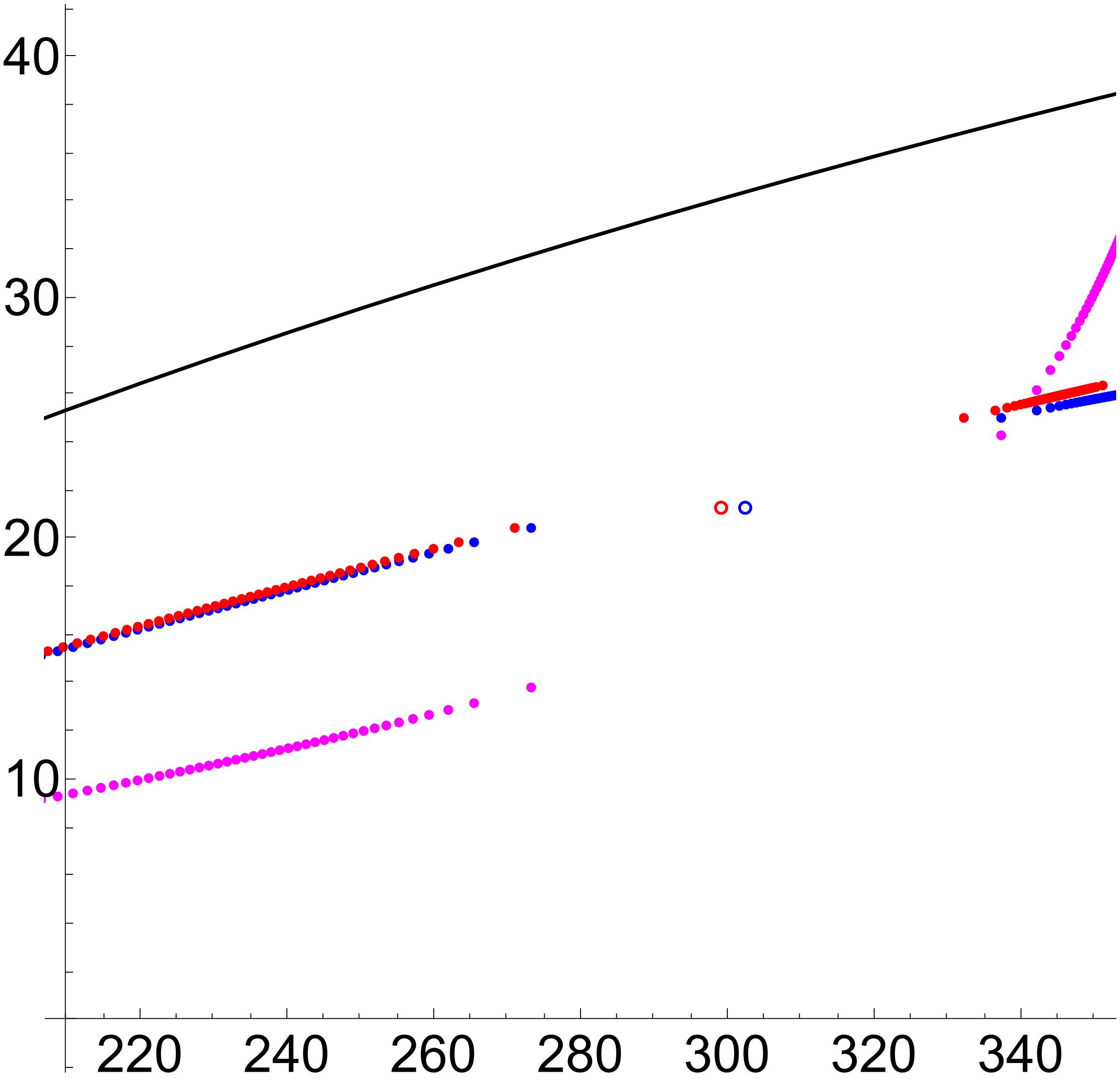


*In[•]:=*

```
(*Show[fmAciP1, McikMP1, McikMP2, McikMP3,
 McikMP4, McikMP5, McikMP6, PlotRange → All,
 AxesStyle → Directive[Black, 28], PlotStyle → {Black, Thick} ]*)
```

*In[•]:=*

```
(*Show[fmAciP1, MciAvP1, MciAvP2, MciAvP3,
 MciAvP4, MciAvP5, MciAvP6, PlotRange → All,
 AxesStyle → Directive[Black, 28], PlotStyle → {Black, Thick} ]*)
```

*In[•]:=*

```
Show[pγ, pgs, pgm, AxesOrigin → {0.125, 0},
 PlotRange → All, AxesStyle → Directive[Black, 28],
 PlotStyle → {Thick}, ImageSize → 500, AspectRatio → 1]
```

*Out[•]=*

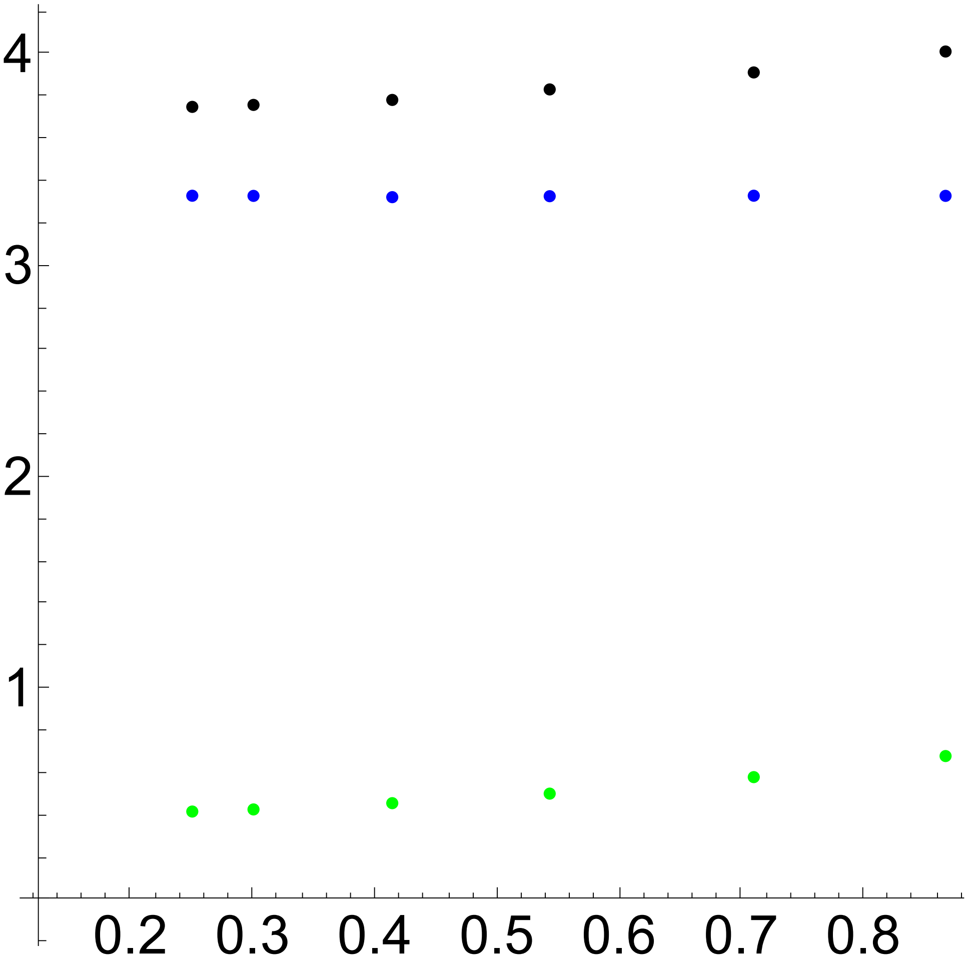

#### Check that true areole mean ci’s recover true material properties gm, giasc

*In[•]:=*

```
ListPlot[Transpose[{NRMSEUT, MgmkErrt}],
 AxesStyle → Directive[Black, 28], PlotRange → All, PlotStyle → {Black, Thick},
 ImageSize → 600, AspectRatio → 1, AxesOrigin → {0, 0}]
```

*Out[•]=*

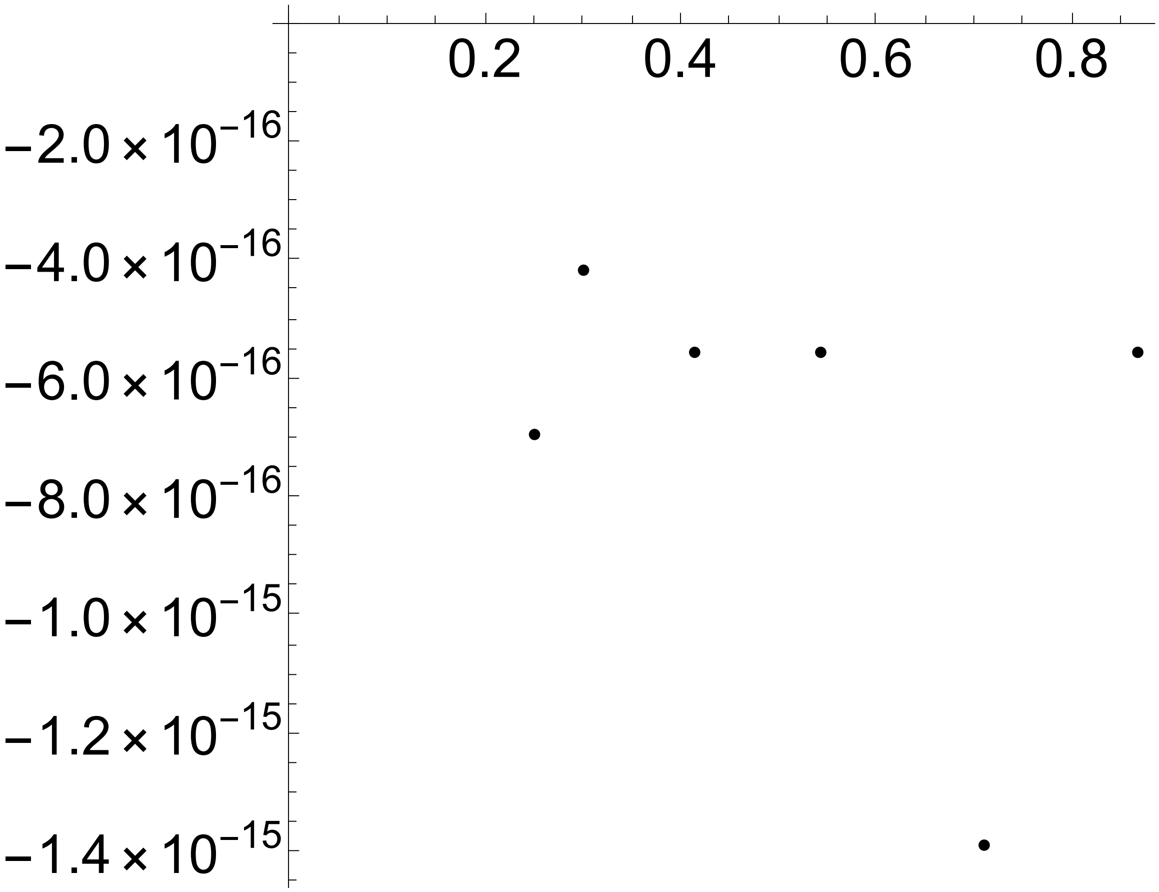

*In[•]:=*

```
ListPlot[Transpose[{NRMSEUT, MgiasckErrt}],
 AxesStyle → Directive[Black, 28], PlotRange → All, PlotStyle → {Black, Thick},
 ImageSize → 600, AspectRatio → 1, AxesOrigin → {0, 0}]
```

*Out[•]=*

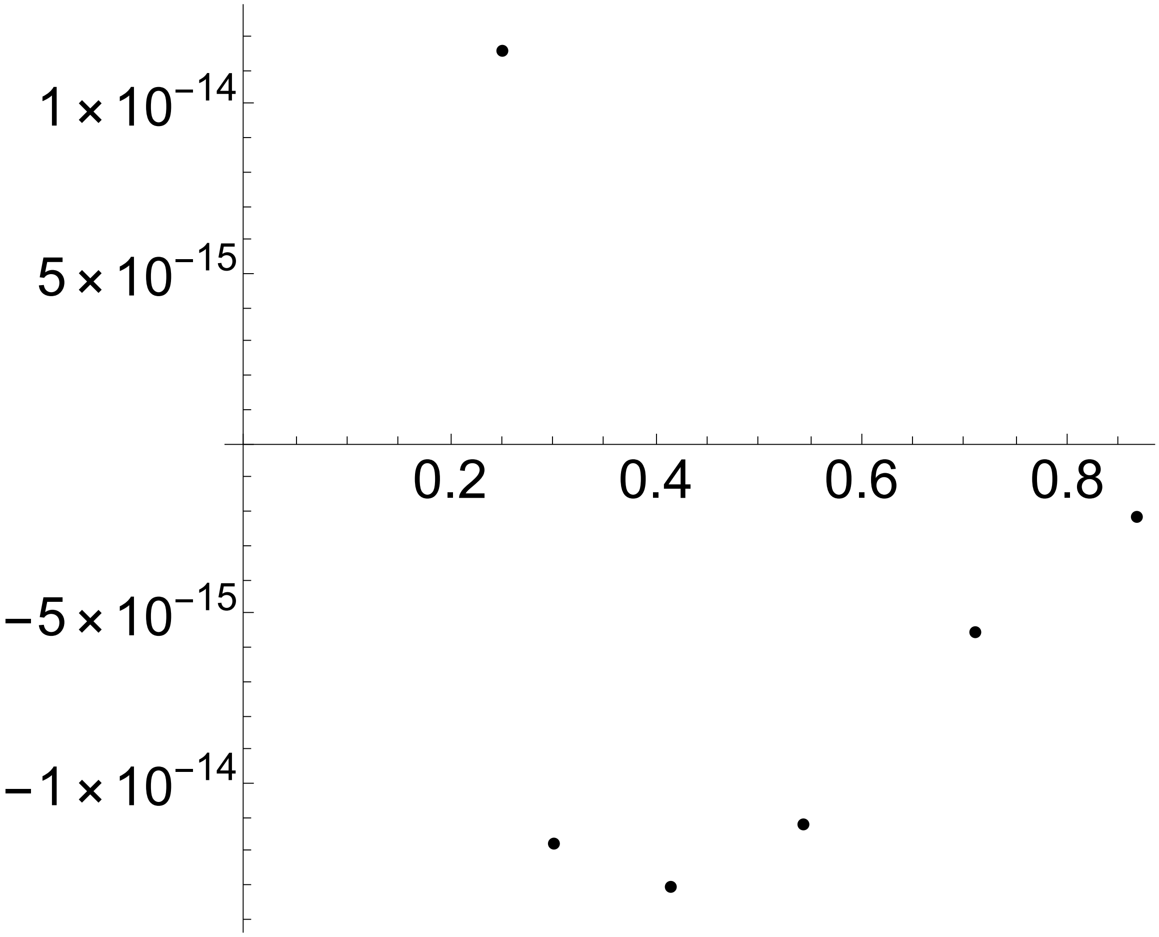

#### Errors in GX inferred ci (using ciL=clow) versus true areole means

*In[•]:=*

```
ListPlot[Transpose[{NRMSEUT, -ciUErrt}], AxesStyle → Directive[Black, 28],
 PlotRange → {{0.125, 0.9}, {-1, 10}}, PlotStyle → {Black, Thick},
 ImageSize → 600, AspectRatio → 1, AxesOrigin → {0.125, -1}]
```

*Out[•]=*

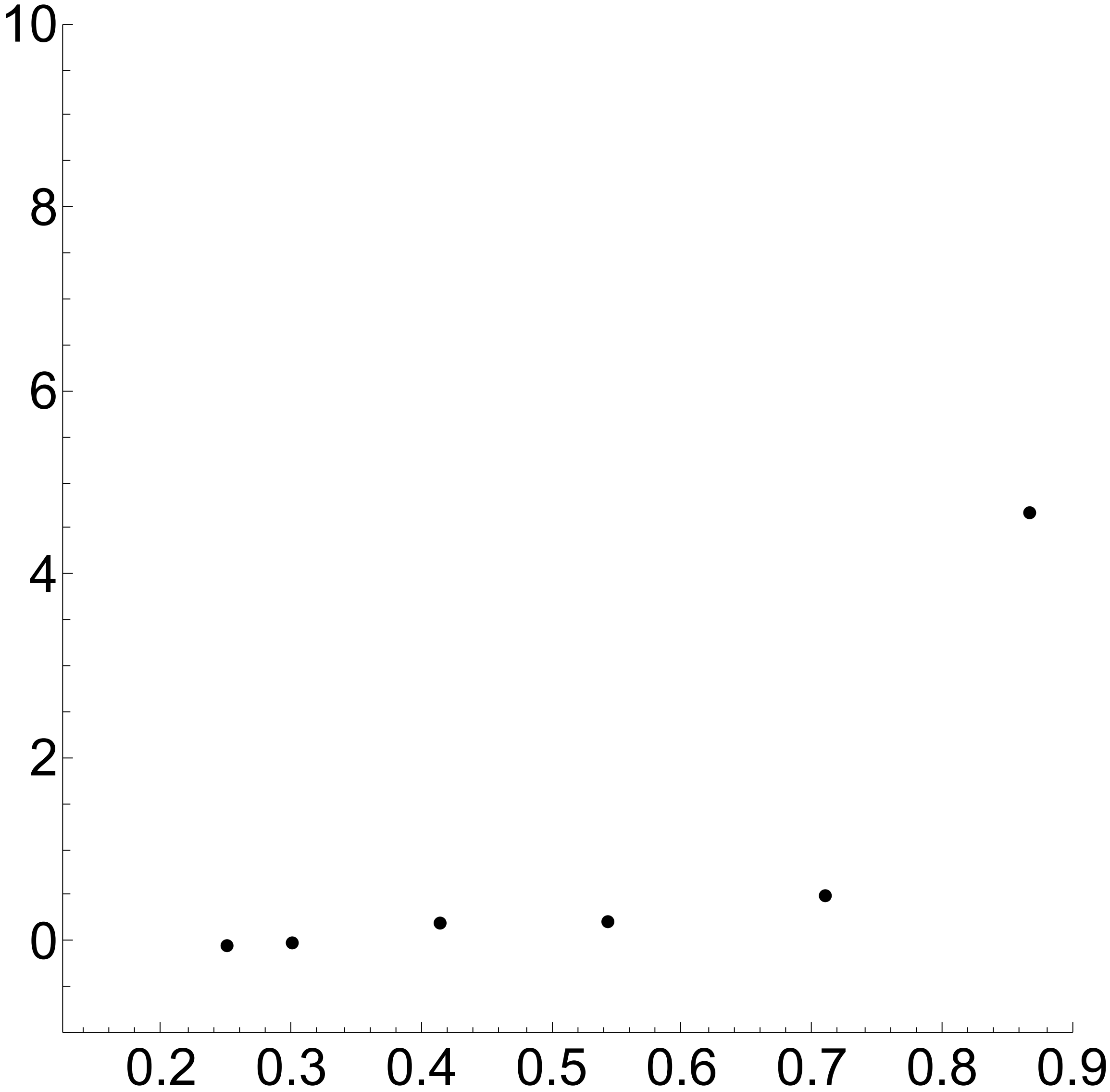

*In[•]:=*

```
ListPlot[Transpose[{NRMSEUT, -ciLErrt}], AxesStyle → Directive[Black, 28],
 PlotRange → {{0.125, 0.9}, {0, 20}}, PlotStyle → {Black, Thick},
 ImageSize → 600, AspectRatio → 1, AxesOrigin → {0.125, 0}]
```

*Out[•]=*

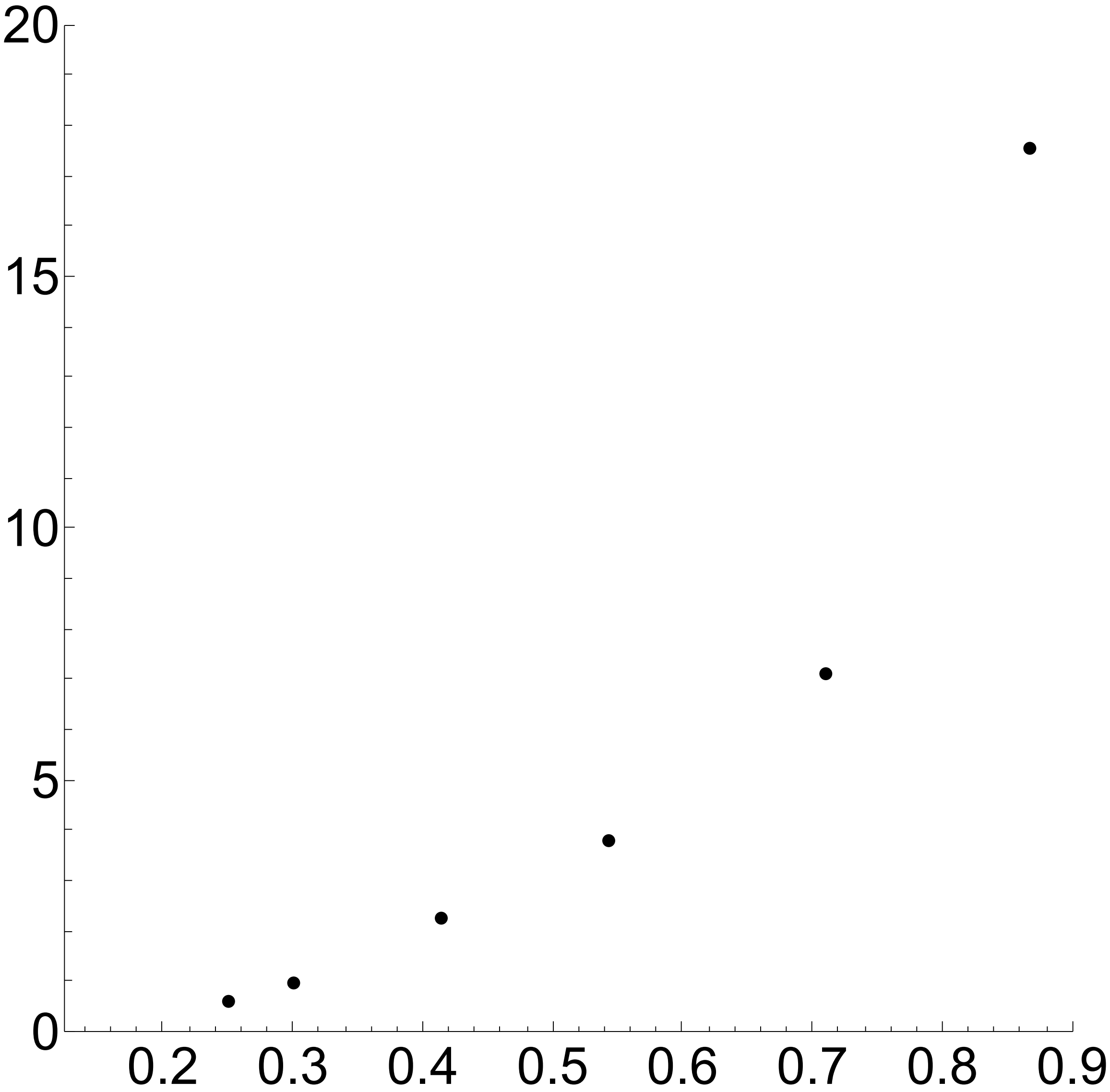

#### Turn NOdci into error as true-ob/true?

*In[•]:=*

```
ListPlot[Transpose[{NRMSEUT, NOdcit}], AxesStyle → Directive[Black, 28],
 PlotRange → {{0.125, 0.9}, {-5, 1}}, PlotStyle → {Black, Thick},
 ImageSize → 600, AspectRatio → 1, AxesOrigin → {0.125, -5}]
```

*Out[•]=*

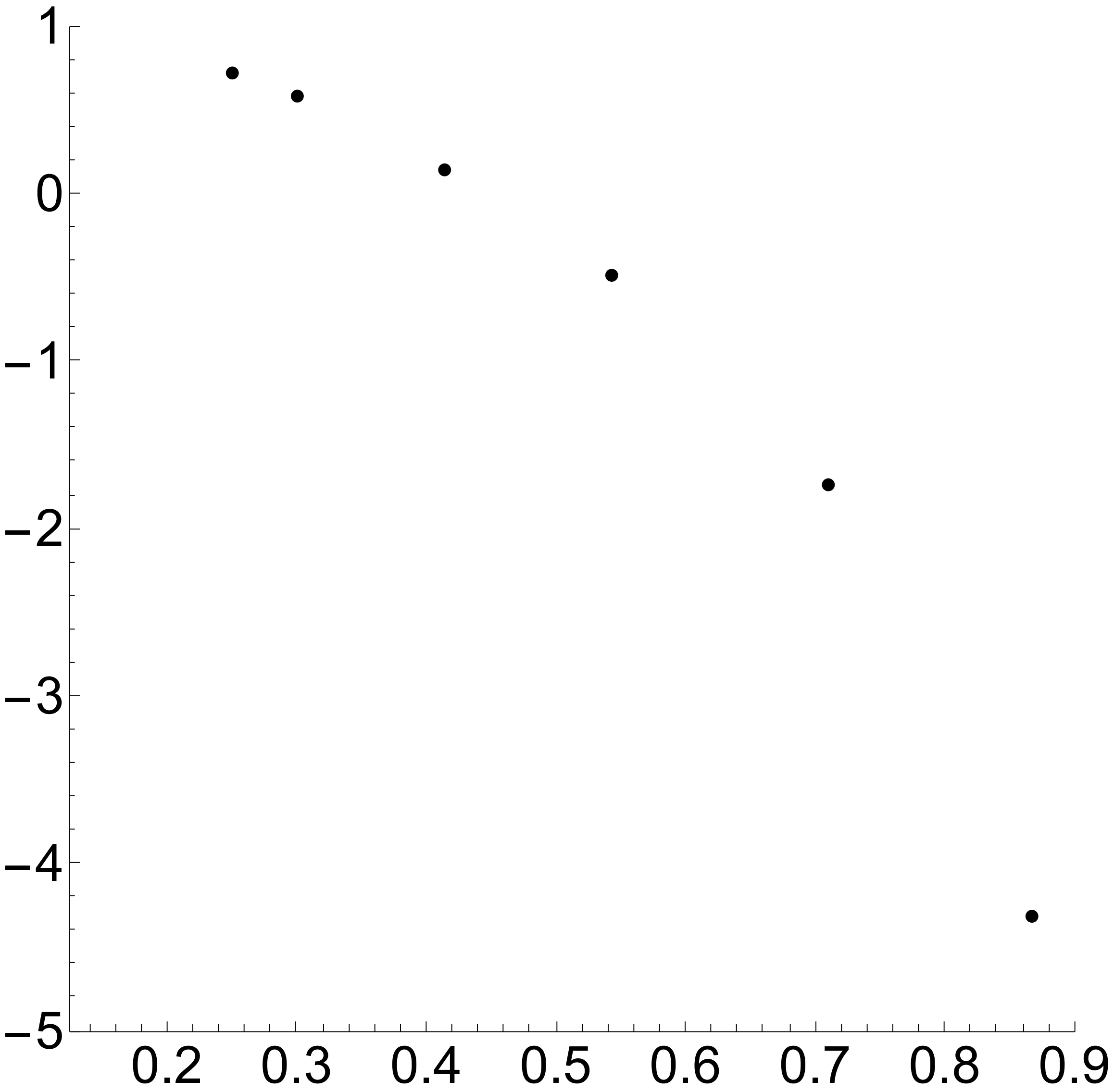

#### Absolute lower co2 flux as proportion of A total (upper surface flux as net lower zero)

*In[•]:=*

```
ListPlot[Transpose[{NRMSEUT, LFAErrt}], AxesStyle → Directive[Black, 28],
 PlotRange → {{0.125, 0.9}, {0, 50}}, PlotStyle → {Black, Thick},
 ImageSize → 600, AspectRatio → 1, AxesOrigin → {0.125, 0}]
```

*Out[•]=*

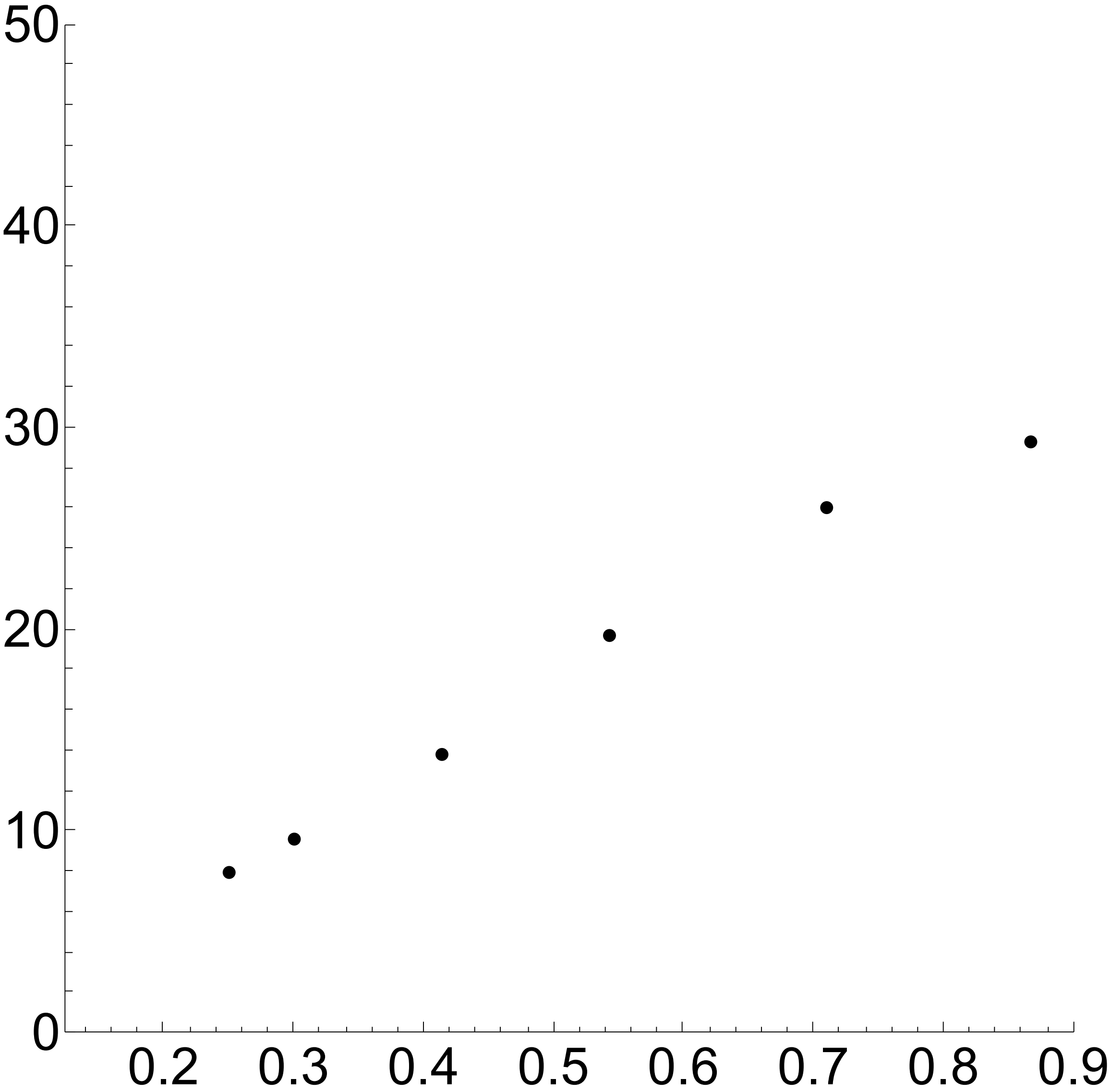

#### Errors in GX inferred conductances versus true (specified) properties

*In[•]:=*

```
ListPlot[Transpose[{NRMSEUT, gsErrt}], AxesStyle → Directive[Black, 28],
 PlotStyle → {Black, Thick}, PlotRange → {{0.125, 0.9}, {-50, 0}},
 ImageSize → 600, AspectRatio → 1, AxesOrigin → {0.125, -50}]
(* This is the arror in 'observed by GX' gsET relative to gsu*)
```

*Out[•]=*

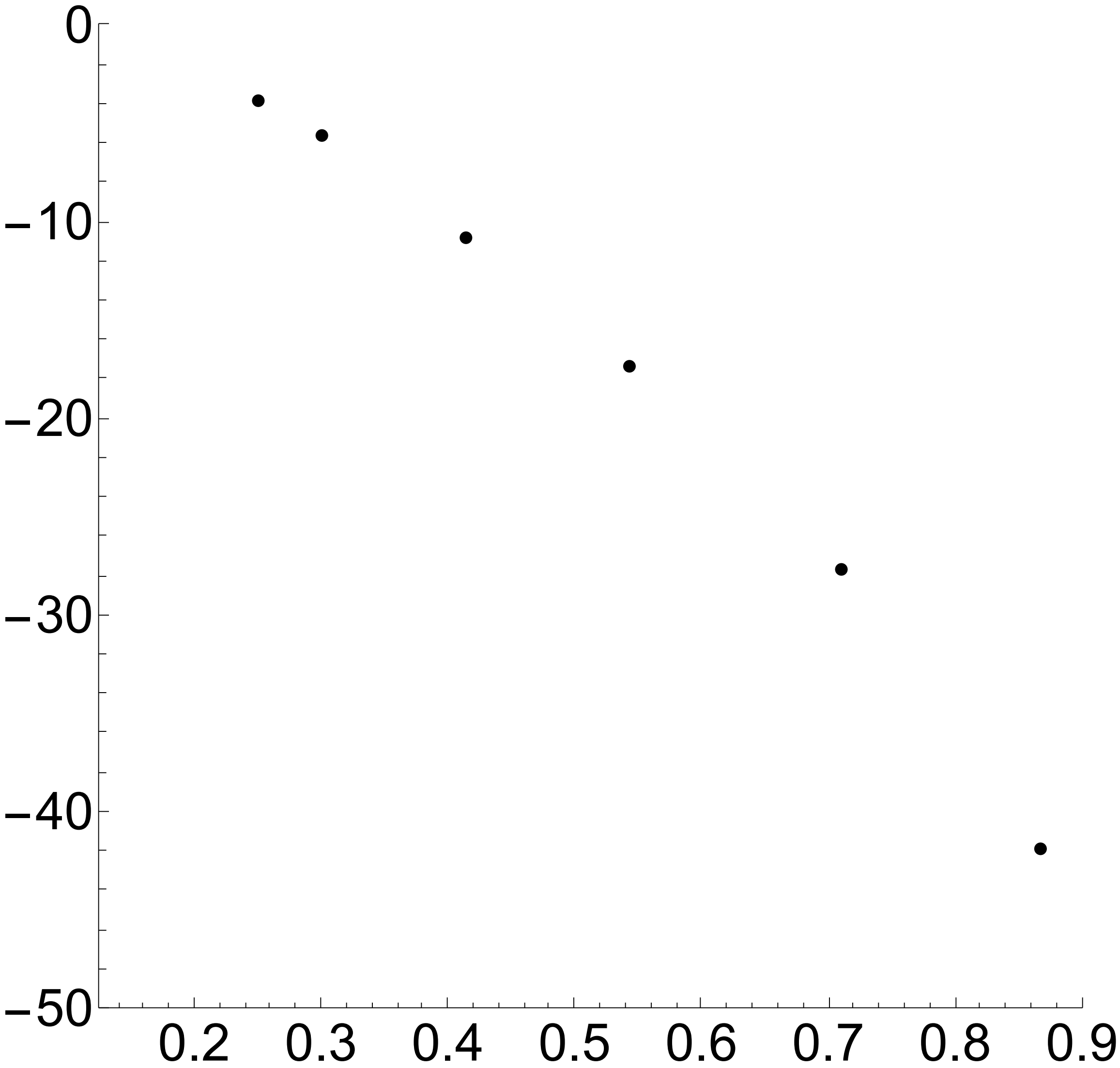

*In[•]:=*

```
ListPlot[Transpose[{NRMSEUT, -gsuErrt}], AxesStyle → Directive[Black, 28],
 PlotRange → {{0.125, 0.9}, {0, -60}}, PlotStyle → {Black, Thick},
 ImageSize → 600, AspectRatio → 1, AxesOrigin → {0.125, -60}]
```

*Out[•]=*

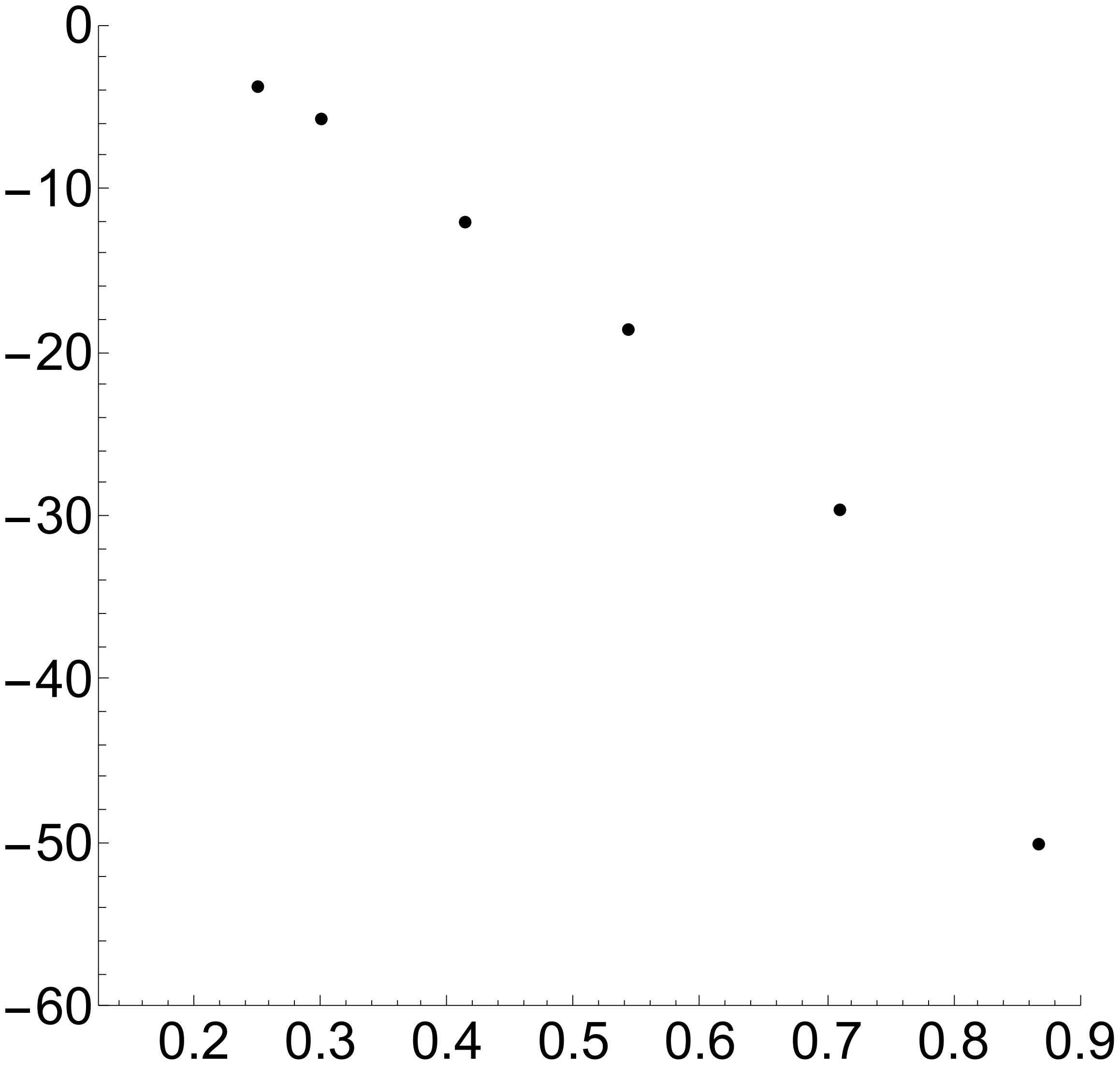

*In[•]:=*

```
ListPlot[Transpose[{NRMSEUT, -OgiascErrt}], AxesStyle → Directive[Black, 28],
 PlotRange → {{0.125, 0.9}, {-350, 1000}}, PlotStyle → {Black, Thick},
 ImageSize → 600, AspectRatio → 1, AxesOrigin → {0.125, -350}]
```

*Out[•]=*

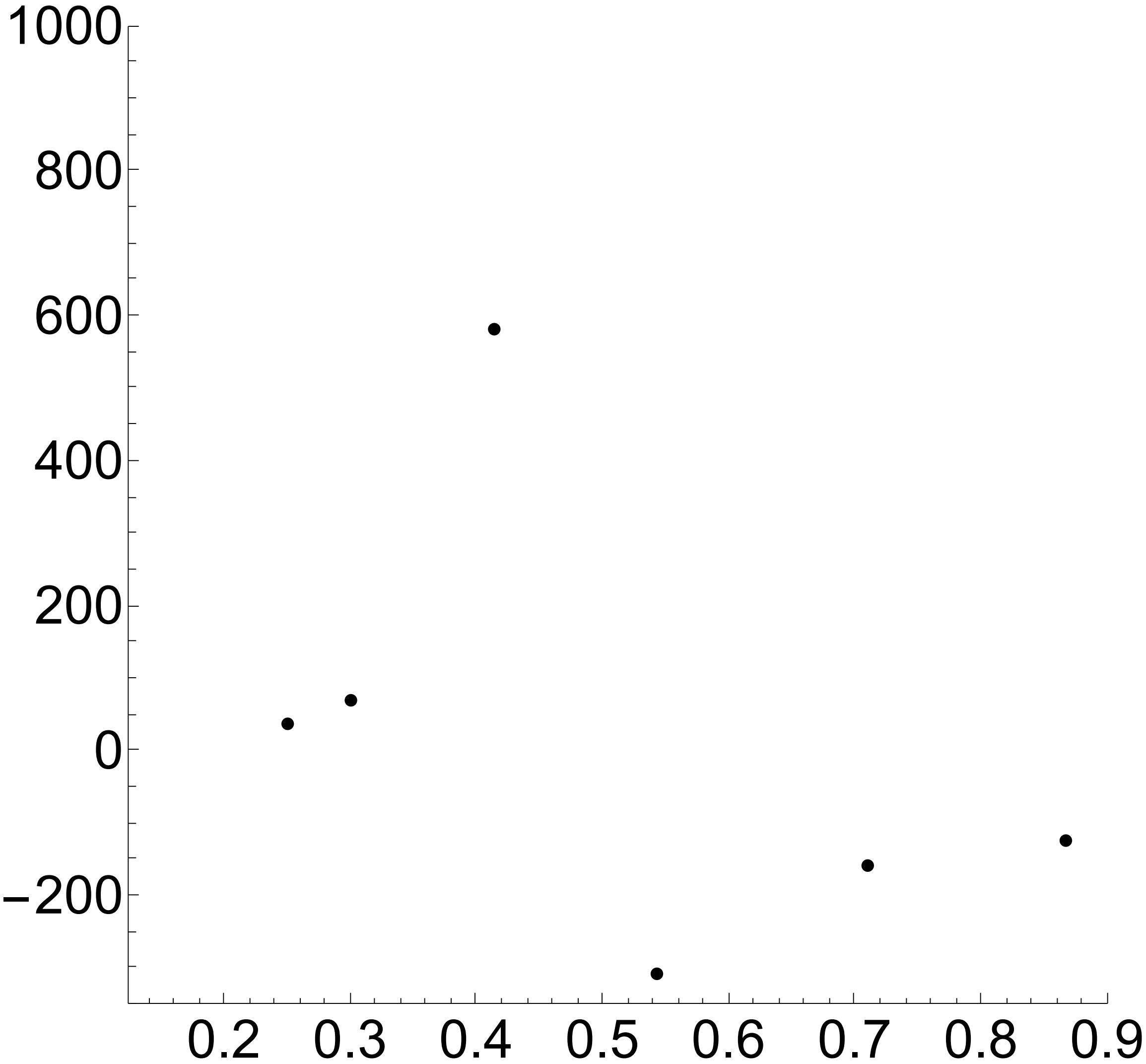

*In[•]:=*

```
ListPlot[Transpose[{NRMSEUT, -OgmErrt}], AxesStyle → Directive[Black, 28],
 PlotRange → {{0.125, 0.9}, {0, -40}}, PlotStyle → {Black, Thick},
 ImageSize → 600, AspectRatio → 1, AxesOrigin → {0.125, -40}]
```

*Out[•]=*

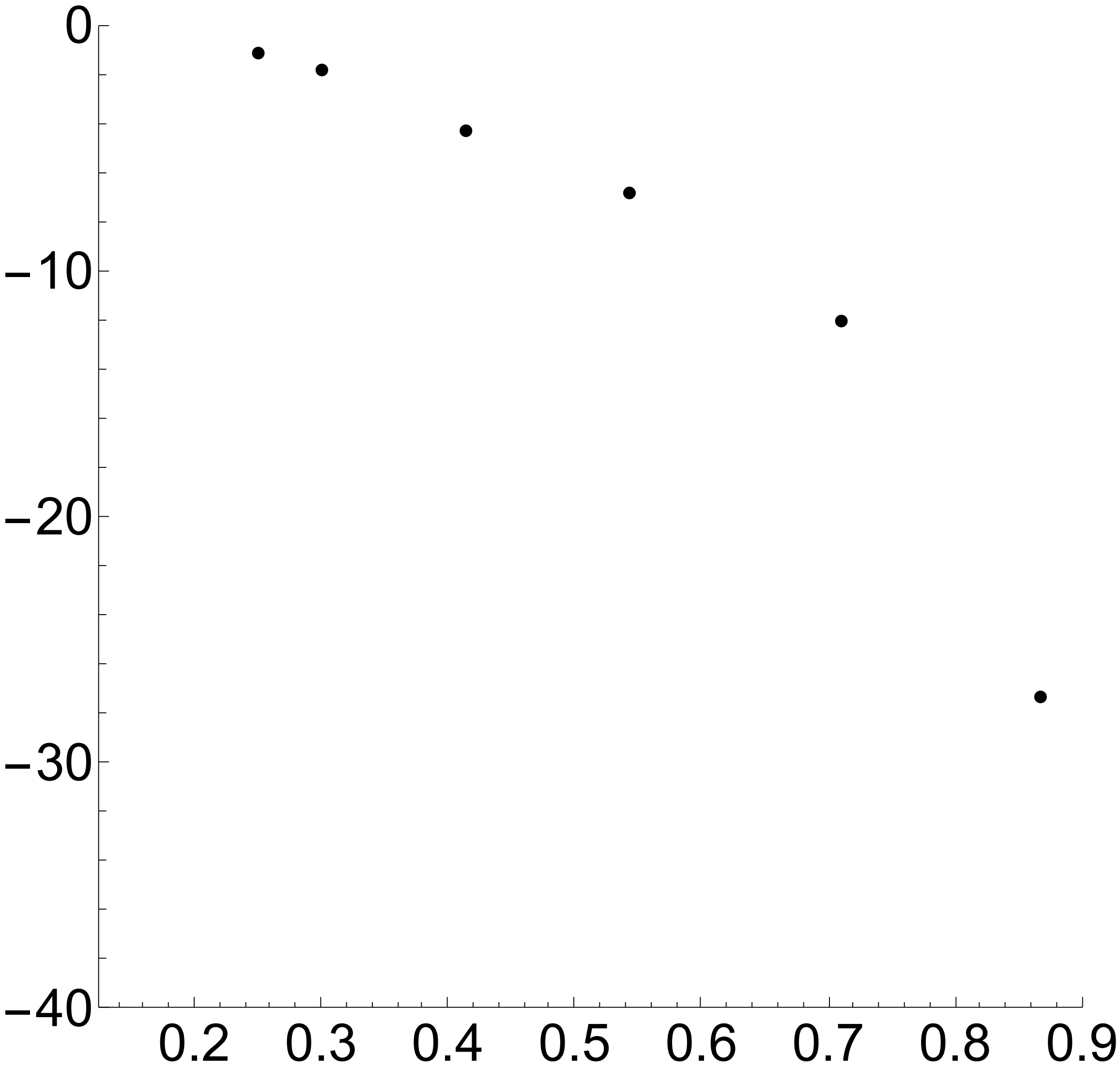
