## Supplementary material for "Ghosts in the machine: Shifting distributions of temperature and stomatal aperture manifest as artifactual behavior in leaf gas exchange variables": Notes S6

In[11081]:=

```
Remove["Global`*"]
```

### Specify distributions and alignment for all simulations

In[11082]:=

```
Dsu1 = 0.5 (PDF[NormalDistribution[.6, 0.15], x]) +
   0.5 (PDF[NormalDistribution[.6, 0.15], x]);
Dsl1 = 0.5 (PDF[NormalDistribution[.6, 0.15], x]) +
   0.5 (PDF[NormalDistribution[.6, 0.15], x]);
```

In[11084]:=

```
Dsu2 = 0.5 (PDF[NormalDistribution[0.5, 0.15], x]) +
   0.5 (PDF[NormalDistribution[.65, 0.15], x]);
Dsl2 = 0.5 (PDF[NormalDistribution[0.5, 0.15], x]) +
   0.5 (PDF[NormalDistribution[.65, 0.15], x]);
```

In[11086]:=

```
Dsu3 = 0.5 (PDF[NormalDistribution[.4 , 0.15], x]) +
   0.5 (PDF[NormalDistribution[.7, 0.15], x]);
Dsl3 = 0.5 (PDF[NormalDistribution[.4 , 0.15], x]) +
   0.5 (PDF[NormalDistribution[.7, 0.15], x]);
```

In[11088]:=

```
Dsu4 = 0.5 (PDF[NormalDistribution[0.3, 0.1], x]) +
   0.5 (PDF[NormalDistribution[.75, 0.15], x]);
Dsl4 = 0.5 (PDF[NormalDistribution[0.3, 0.1], x]) +
   0.5 (PDF[NormalDistribution[.75, 0.15], x]);
```

In[11090]:=

```
Dsu5 = 0.5 (PDF[NormalDistribution[0.2, 0.05], x]) +
   0.5 (PDF[NormalDistribution[.8, 0.15], x]);
Dsl5 = 0.5 (PDF[NormalDistribution[0.2, 0.05], x]) +
   0.5 (PDF[NormalDistribution[.8, 0.15], x]);
```

In[11092]:=

```
Dsu6 = 0.5 (PDF[NormalDistribution[0.1, 0.03], x]) +
   0.5 (PDF[NormalDistribution[.85, 0.15], x]);
Dsl6 = 0.5 (PDF[NormalDistribution[0.1, 0.03], x]) +
   0.5 (PDF[NormalDistribution[.85, 0.15], x]);
```

In[11094]:=

```
alignlist = {1, 1, 1, 1, 1, 1};
```

In[11095]:=

```
xrange = 1.6;
```

### Areole ci model: Dimensional parameters non-varying. Set giascref from state 1 that is carried across all states.

In[11096]:=

```
Anum = 100; (* Number of distinct areoles for discretization *)
```

In[11097]:=

```
L = 200 × 10^-6; (*  m leaf thickness cotton *)
```

In[11098]:=

```
τ = 1; (* tortuosity, path/length squared, max plausible? *)
ϕ = 0.5 ; (* air fraction *)
```

In[11100]:=

```
cD = 40.2 * 2.5 × 10^-5 ;
(* molar vol  air times diff water vapor scaled to co2, molar conductivity *)
```

In[11101]:=

```
(*cu= 400 *10^-6;  mol co2 /  mol air,
actually is mole fraction not concentration  *)
(*cl= 400 *10^-6;*)
```

In[11102]:=

```
Atot = 18 × 10^-6 ;(*umol m-2 s-1 seed value for solver*)
```

In[11103]:=

```
Amin = 4 × 10^-6;
```

In[11104]:=

```
Amax = 36 × 10^-6;
```

In[11105]:=

$$\text{gias} = 1 \Big/ \frac{\tau \, L}{\phi \; cD};$$ `(* mol/m2/s, all water conductances have this unit *)`

In[11106]:=

```
γm = gias
```

Out[11106]=

```
2.5125
```

In[11107]:=

```
giasc = gias / 1.6; (* convert to co2 *)
```

In[11108]:=

```
giascRef;(* From State 1 Ogiasc reference state *)
```

In[11109]:=

```
gm = .2; (* 0.1 mol m-2 s-1*)
```

### Farquhar model parameters and functions: these assume a leaf area basis

In[11110]:=

```
vcm = 100 × 10^-6 ;(* 125 base mol m-2 s-2 Vc max *)
```

In[11111]:=

```
Kc = 318 × 10^-6 ; (* 318 base Michaelis constant for co2, mol mol-1 *)
```

In[11112]:=

```
Ko = 0.471; (* Michaelis constant for o2, mol mol-1 *)
```

In[11113]:=

```
O2 = 0.21 ;(* mole fraction O2 *)
```

In[11114]:=

```
J = 150 10^-6; (* mol e- m-2 s-1*)
```

In[11115]:=

```
Rd = 0; (* dark respiration rate*)
```

In[11116]:=

```
calist = {50, 100, 150, 200, 250, 300, 350, 400, 450} 10^-6;
(* mol fraction of co2: restricted to Range where Av applies *)
```

In[11117]:=

```
Γ = 40 × 10^-6; (* co2 compensation mole fraction without dark Rd*)
```

In[11118]:=

$$Av = \frac{vcm\,(cc - \Gamma)}{\text{Abs}[cc] + Kc\left(1 + \frac{O2}{Ko}\right)} - Rd; \text{ (*c limited *)}$$

In[11119]:=

$$Aj = \frac{J\,(cc - \Gamma)}{4\,(\text{Abs}[cc] + 2\,\Gamma)} - Rd; \text{ (*c saturated EJ limited *)}$$

In[11120]:=

```
Ap1 = Plot[Min[Av, Aj], {cc, 0, 10^-6 × 500}, PlotStyle → {Black, Dashed}]
```

Out[11120]=

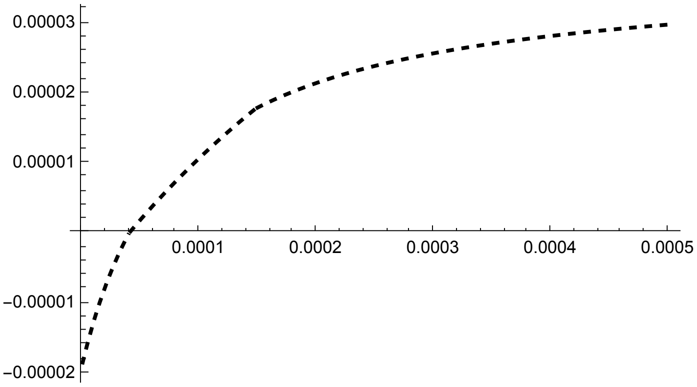

In[11121]:=

```
Ap2 = Plot[Av, {cc, 0, 10^-6 × 500}, PlotStyle → {Blue, Dashed}]
```

Out[11121]=

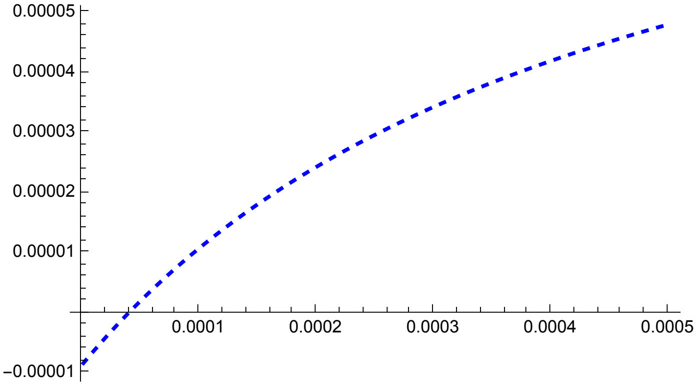


In[11122]:=

```
Ap3 = Plot[Aj, {cc, 0, 10^-6 × 500}, PlotStyle → {Red, Dashed}]
```

Out[11122]=

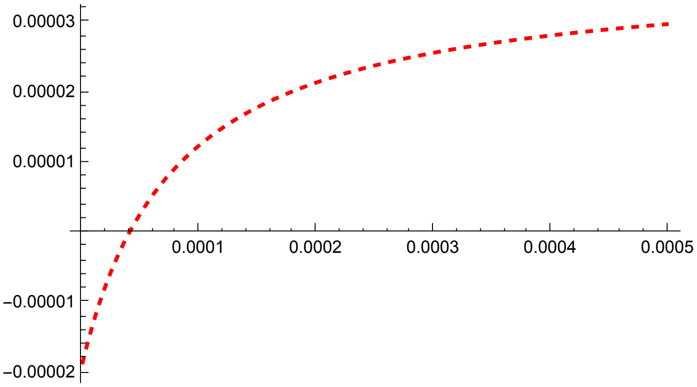


In[11123]:=

```
Show[Ap1, Ap2, Ap3]
```

Out[11123]=

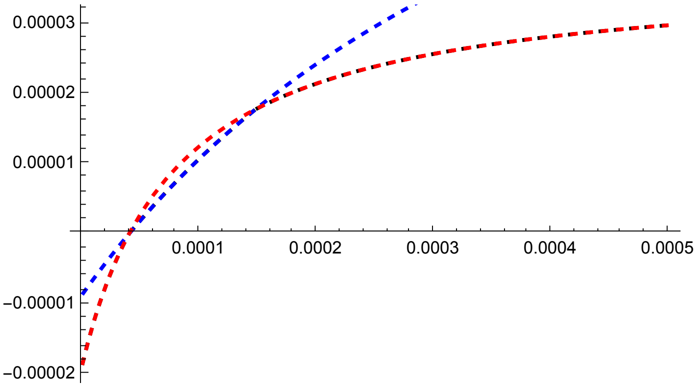

#### Dummy variables for the surface conductances of an areole and comp specific A

In[11124]:=

```
gu;(* water units, converted to c unitsin solution,
gs upper, scale to whole leaf when pasing to
 solution to match Farquhar model scale of vcmax: mol/m2/s *)
```

In[11125]:=

```
gl;(* water units, converted to c unitsin solution,
gs upper, scale to whole leaf when pasing to
 solution to match Farquhar model scale of vcmax: mol/m2/s *)
```

In[11126]:=

```
A; (* scaled to whole leaf,
so divide total across all areoles by num of areoles Anum.*)
```

In[11127]:=

```
cl;
```

In[11128]:=

```
cu;
```

#### Non-Dimensional parameters

In[11129]:=

$$\Delta c = 1.6 \frac{A \, \tau \, L}{\phi \; cD};$$

(* char mol frac diff,
if all A diffused whole thickness. Small! *)

In[11130]:=

$$cU = \frac{cu}{\Delta c};$$

(* upper cuvette co2 versus drop across leaf
if all A diffused across whole leaf: say 400/40 umol *)

$$cL = \frac{cl}{\Delta c};$$

$$BU = \frac{gu \, \tau \, L}{\phi \; cD};$$

(*ratio of upper gs to g for ias, say 800 vs 500 mmol/m2/s *)

$$BL = \frac{gl \, \tau \, L}{\phi \; cD};$$

#### Dimensional Solution: CO2 concentration profile in mol/mol for an areole based on observed surface conductances and A

In[11134]:=

$$a1 = BU \, \frac{BL \, BU \, cU + BU \, cU + BL \, cL - 0.5 \, BL - 1}{(BL \; BU + BU + BL)} - BU \, cU;$$

In[11135]:=

$$a2 = \frac{BU\ cU + BL\ cL - 0.5\ BL + BL\ BU\ cU - 1}{(BL\ BU + BU + BL)};$$

In[11136]:=

$$c[gu\_, gl\_, A\_] := \text{Evaluate}\left[\Delta c \left(\frac{z\wedge 2}{2\ L\wedge 2} + a1\ \frac{z}{L} + a2\right)\right]$$

```
(* mol/mol  CO2 *)
```

##### State colors for distributions plots

In[11137]:=

```
clist = {Black, Blue, Green, Red, Orange, Magenta};
```

### 1. Create bimodal distribution of stomatal conductances as function of instances on y axis

##### Specify upper and lower gs distributions (normalized to leaf area), alignment (1,0), and # of areoles for discretization (Anum)

In[11138]:=

```
State = 1;
align = alignlist〚State〛;
(* set alighment to 1 for upper low matched to lower low gs,
or 0 for upper low matched to lower high gs *)
(* number of areoles *)
```

In[11140]:=

```
ToExpression["γu=" <> "Dsu" <> ToString[Evaluate[State]]]
```

Out[11140]=

$$2.65962\ e^{-22.2222\ (-0.6+x)^2}$$

In[11141]:=

```
ToExpression["γl=" <> "Dsl" <> ToString[Evaluate[State]]]
```

Out[11141]=

$$2.65962\ e^{-22.2222\ (-0.6+x)^2}$$

##### Find normalization condition: Laisk eq 4 such that y axis is proportion of all stomata/leaf area characterized by that conductance value given by the x axis

In[11142]:=

$$\text{norm} = \text{Re}\left[\int_0^\infty \gamma u\ dx\right]$$

Out[11142]=

0.999968

In[11143]:=

$$\gamma un = \gamma u / norm$$

Out[11143]=

$$2.6597\, e^{-22.2222\,(-0.6+x)^2}$$

In[11144]:=

$$Re\left[\int_0^{\infty} \gamma un \, dx\right]$$

Out[11144]=

1.

In[11145]:=

```
p = Plot[γun, {x, 0, xrange}, PlotRange → All, PlotStyle → {clist〚State〛, Thick}]
```

Out[11145]=

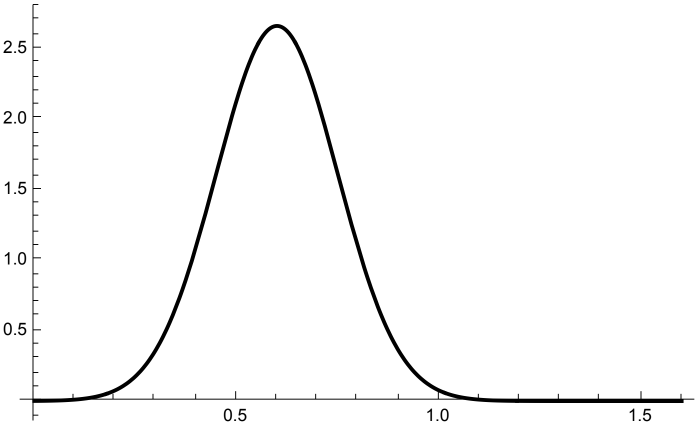


#### What is the mean values of this distribution of conductances?

In[11146]:=

$$gsu = Re\left[\int_0^{\infty} \gamma un \; x \, dx\right]$$

Out[11146]=

0.60002

#### Try to discretize gs; first find the bounding gs values from low to high that describe equal fractions of leaf area

In[11147]:=

```
Clear[y]
```

In[11148]:=

```
gint = Table[0, Anum];
```

In[11149]:=

```
areole = Table[0, Anum];
```

In[11150]:=

```
Do[sol = NSolve[∫_0^y γun ⅆx == i / Anum, y, Reals];
 areole〚i〛 = i / Anum - (i - 1) / Anum;
 y = y /. sol;
 gint〚i〛 = y〚1〛;
 Clear[y], {i, 1, Anum - 1}]
```

In[11151]:=

```
SolL = NSolve[∫_0^y γun ⅆx == .99999, y, Reals]
```

Out[11151]=

```
{{y → 1.23973}}
```

In[11152]:=

```
yL = y /. SolL
```

Out[11152]=

```
{1.23973}
```

In[11153]:=

```
gint〚Anum〛 = yL〚1〛
```

Out[11153]=

```
1.23973
```

##### Find the average value of gs for each of these intervals

In[11154]:=

```
gdisc = Table[0, Length[gint]];
```

In[11155]:=

```
gdisc〚1〛 = Re[∫_0^gint〚1〛 γun x ⅆx]
```

Out[11155]=

```
0.00201119
```

In[11156]:=

```
Do[gdisc〚i〛 = Re[∫_gint〚i-1〛^gint〚i〛 γun x ⅆx], {i, 2, Anum}]
```

##### gdisc are the average conductances for each equal area patch of areole (1/L): sum them up to find the global average (equal weights add to 1)

In[11157]:=

$$\sum_{i=1}^{\text{Anum}} \text{gdisc}[\![i]\!]$$

Out[11157]=

```
0.600007
```

#### Lower surface

#### Find normalization condition such that y axis is proportion of all stomata/leaf area characterized by that conductance value given by the x axis

In[11158]:=

$$\text{norm} = \text{Re}\left[\int_0^\infty \gamma l \, dx\right]$$

Out[11158]=

0.999968

In[11159]:=

$$\gamma ln = \gamma l / \text{norm}$$

Out[11159]=

$$2.6597 \, e^{-22.2222 \, (-0.6+x)^2}$$

In[11160]:=

$$\text{Re}\left[\int_0^\infty \gamma ln \, dx\right]$$

Out[11160]=

1.

In[11161]:=

```
pd = Plot[-γln, {x, 0, xrange}, PlotStyle → {clist〚State〛, Thick}, PlotRange → All]
```

Out[11161]=

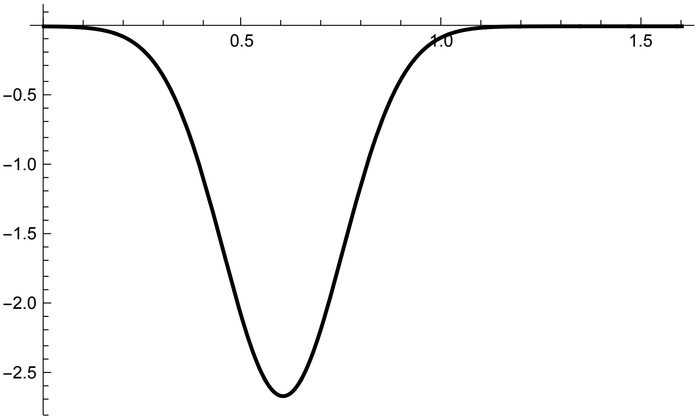


#### What is the mean values of this distribution of conductances?

In[11162]:=

$$\text{gsl} = \text{Re}\left[\int_0^\infty \gamma ln \, x \, dx\right]$$

Out[11162]=

0.60002

#### Try to discretize gs; first find the bounding gs values from low to high that describe equal fractions of leaf area

In[11163]:=

```
Clear[y]
```

In[11164]:=

```
gintl = Table[0, Anum];
```

In[11165]:=

```
areole = Table[0, Anum];
```

In[11166]:=

```
Do[sol = NSolve[∫_0^y γln ⅆx == i / Anum, y, Reals];
 areole〚i〛 = i / Anum - (i - 1) / Anum;
 y = y /. sol;
 gintl〚i〛 = y〚1〛;
 Clear[y], {i, 1, Anum - 1}]
```

In[11167]:=

```
SolL = NSolve[∫_0^y γln ⅆx == .99999, y, Reals]
```

Out[11167]=

```
{{y → 1.23973}}
```

In[11168]:=

```
yL = y /. SolL
```

Out[11168]=

```
{1.23973}
```

In[11169]:=

```
gintl〚Anum〛 = yL〚1〛
```

Out[11169]=

```
1.23973
```

#### Find the average value of gs for each of these intervals

In[11170]:=

```
gdiscL = Table[0, Length[gint]];
```

In[11171]:=

```
gdiscl = Table[0, Length[gint]];
```

In[11172]:=

```
gdiscL〚1〛 = Re[∫_0^(gintl〚1〛) γln x ⅆx]
```

Out[11172]=

```
0.00201119
```

In[11173]:=

```
Do[gdiscL〚i〛 = Re[∫_(gintl〚i-1〛)^(gintl〚i〛) γln x ⅆx], {i, 2, Anum}]
```

gdisc are the average conductances for each equal area patch of areole (1/L): sum them up to find the global average (equal weights add to 1)

In[11174]:=

$$\sum_{i=1}^{\text{Anum}} \text{gdiscL}[\![i]\!]$$

Out[11174]=

```
0.600007
```

Both gdisc gdiscL run low to high: To invert gdiscl for unaligned, or preserve order for aligned

In[11175]:=

```
If[align ≠ 1, Do[gdiscl〚i + 1〛 = gdiscL〚Anum - i〛, {i, 0, Anum - 1}], gdiscl = gdiscL];
```

Find $\gamma$ta, the total true conductance of each areole as seen by an inert gas transiting across leaf

In[11176]:=

```
γta = Table[0, Anum];
```

In[11177]:=

$$\text{Do}\left[\gamma\text{ta}[\![i]\!] = \frac{1}{\frac{1}{\text{gdisc}[\![i]\!]} + \frac{\text{Anum}}{\gamma\text{m}} + \frac{1}{\text{gdiscl}[\![i]\!]}}, \{i, 1, \text{Anum}\}\right]$$

Sum total conductances of each areole in parallel across leaf to find total leaf conductance as for inert gas,
and also sum the stomatal (surface) conductances of each areole for each surface, and then use these to find the conventional Ohmic definition of whole leaf gm [1/gm=1/gt-1/gsu-1/gsl], gmd (as opposed to the true value, $\gamma$m):

In[11178]:=

$$\gamma\text{td} = \sum_{i=1}^{\text{Anum}} \gamma\text{ta}[\![i]\!] \; ;$$

In[11179]:=

$$\text{gsu} = \sum_{i=1}^{\text{Anum}} \text{gdisc}[\![i]\!] \; ;$$

In[11180]:=

$$\text{gsl} = \sum_{i=1}^{\text{Anum}} \text{gdiscl}[\![i]\!] \; ;$$

In[11181]:=

```
gst = 1 / (1 / gsu + 1 / gsl);
```

In[11182]:=

$$\text{gmd} = \frac{1}{\frac{1}{\gamma\text{td}} - \frac{1}{\text{gsu}} - \frac{1}{\text{gsl}}};$$

##### Plot areole by areole conductances: upper, lower total (in parallel for CO2 uptake, not inert gas transport)

In[11183]:=

```
pu = ListPlot[Anum * gdisc, PlotStyle → clist〚State〛];
```

In[11184]:=

```
pl = ListPlot[Anum * gdiscl, PlotStyle → clist〚State〛];
```

In[11185]:=

```
gdiscT = Table[0, Anum];
```

In[11186]:=

```
Do[gdiscT〚i〛 = Anum (gdisc〚i〛 + gdiscl〚i〛), {i, 1, Anum}]
```

In[11187]:=

```
pT = ListPlot[gdiscT, PlotStyle → clist〚State〛];
```

##### Describe normalized dispersion of areole conductances around mean for each surface

In[11188]:=

```
sqergsu = Table[0, Anum];
sqergsl = Table[0, Anum];
```

In[11190]:=

```
Do[sqergsu〚i〛 = (Anum gdisc〚i〛 - gsu)^2, {i, 1, Anum}]
```

In[11191]:=

```
Do[sqergsl〚i〛 = (Anum gdiscl〚i〛 - gsl)^2, {i, 1, Anum}]
```

In[11192]:=

```
RMSEU = Sqrt[Total[sqergsu] / Anum];
```

In[11193]:=

```
RMSEL = Sqrt[Total[sqergsl] / Anum];
```

In[11194]:=

```
NRMSEU = RMSEU / gsu;
NRMSEL = RMSEL / gsl;
```

---

#### Calculations of areole by areole A for Wong exp with net A from lower cuvette zero

##### As vcmax is scaled to whole leaf, need to solve each areole as if it were a whole leaf: gs is re-normalized to whole leaf by Anum, and when totaling Ak to find gas exchange observed value (whole leaf) divide total by Anum.

#### For Wong exp, simultaneously fit co2 in lower cuvette ‘cl’ and all Ak subject to constraint that sum of all lower co2 fluxes “Alow’ is zero. Ak is areole assimilation, Alow and Ahigh are the co2 fluxes across lower and upper areole surfaces.

#### Declare variables

In[11196]:=

```
Ak = Table[Symbol["A" <> ToString[i]], {i, Anum}];
```

In[11197]:=

```
Avk = Table[0, Length[Anum]];
```

In[11198]:=

```
solk = Table[0, Anum];
ciUk = Table[0, Anum];
ciLk = Table[0, Anum];
AUk = Table[0, Anum];
ALk = Table[0, Anum];
At = Table[Atot, Length[Ak]];
Aktot = Table[0, Anum];
lowA = Table[0, Anum];
highA = Table[0, Anum];
avgc = Table[0, Anum];
cck = Table[0, Anum];
fc = Table[0, Anum];
sol = Table[0, Length[calist]]
```

Out[11210]=

```
{0, 0, 0, 0, 0, 0, 0, 0, 0}
```

#### Create a table of areole solutions to be solved for individual Aks and cl given stomatal distributions and cu.

In[11211]:=

```
Do[fc〚i〛 = c[Anum gdisc〚i〛, Anum gdiscl〚i〛, Ak〚i〛], {i, 1, Anum}]
(* At this point Ak is a list of variables A1,A2...A100 *)
```

In[11212]:=

```
fc;
```

#### Find expressions from avg ci for cc,k to feed into Farquhar model to find areole specific A (Ak)

In[11213]:=

$$\text{avgc} = \frac{1}{L} \int_0^L \text{fc} \, dz;$$

In[11214]:=

```
cck = avgc - Ak / gm;
```

#### Find expressions for fluxes of CO2 from each areole as functions of Ak and cl

In[11215]:=

$$\text{lowA} = -\frac{\phi\ \text{cD}}{1.6\ \tau}\ \partial_z\ \text{fc}\ /.\ z \to L;$$

In[11216]:=

$$\text{highA} = -\frac{\phi\ \text{cD}}{1.6\ \tau}\ \partial_z\ \text{fc}\ /.\ z \to 0;$$

#### Find expressions for Farquhar model A for each areole Avk from avg ci expressions as functions of Ak and cl and start equation list with constraint all lower fluxes sum to zero

In[11217]:=

```
Avk = Av /. cc → cck;
```

In[11218]:=

```
Ajk = Aj /. cc → cck;
```

In[11219]:=

```
EQlist = Table[0, Anum + 1];
```

In[11220]:=

```
EQlist〚1〛 = Total[lowA] == 0;
```

In[11221]:=

```
EQlist;
```

#### Add equalities between Farquhar model total assimilation per areole ‘Avk’ and total flux across upper and lower surfaces ‘highA-lowA’ (note sign convention: lower out is positive)

In[11222]:=

```
Do[ EQlist〚i + 1〛 = Min[Avk〚i〛, Ajk〚i〛] == highA〚i〛 - lowA〚i〛, {i, 1, Anum}]
seeds = Table[0, Anum + 1];
```

In[11224]:=

```
seeds〚1〛 = Transpose[{cl, cu}];
```

In[11225]:=

```
Aseed = Transpose[{Ak, At}];
```

In[11226]:=

```
Do[seeds〚i + 1〛 = Aseed〚i〛, {i, 1, Anum}];
```

#### Find solution to system for areole specific Ak and cl by equating all lower fluxes to zero
#### Loop through all ca values for A/ci curve, setting cu to ca and then solving system and building table of solutions for each ca.

In[11227]:=

```
seeds;
```

In[11228]:=

```
Do[ca = calist〚j〛;
 EQlistcu = EQlist /. cu → calist〚j〛;
 seedscu = seeds /. cu → calist〚j〛;
 sol〚j〛 = FindRoot[EQlistcu, seedscu, MaxIterations → 200], {j, 1, Length[calist]}]
```

#### Pull out particular solutions at ca=400 ‘calist[[8]]’ for all areole assimilation rates ‘Ak’ and and all areole ci gradients ‘fc.’

In[11229]:=

```
Aksol = Ak /. sol〚8〛 /. cu → calist〚8〛;
```

In[11230]:=

```
fcsol = fc /. sol〚8〛 /. cu → calist〚8〛;
```

#### Find upper and lower ci cl

In[11231]:=

```
ciUk = fcsol /. z → 0 /. cu → calist〚8〛;
```

In[11232]:=

```
ciLk = fcsol /. z → L /. cu → calist〚8〛;
```

In[11233]:=

```
clow = cl /. sol〚8〛 /. cu → calist〚8〛;
```

In[11234]:=

```
dcik = (ciUk - ciLk); (* dci for each areole *)
```

#### Find areole scale fluxes (pos is inward: sum for each leaf surface and add for total A) from cu=400 sol

In[11235]:=

$$\text{Do}\left[\text{AUk}[\![i]\!] = \frac{\text{gdisc}[\![i]\!]}{1.6}\,(\text{cu} - \text{ciUk}[\![i]\!]), \{i, 1, \text{Anum}\}\right]$$

In[11236]:=

$$\text{Do}\left[\text{ALk}[\![i]\!] = \frac{\text{gdiscl}[\![i]\!]}{1.6}\,(\text{clow} - \text{ciLk}[\![i]\!]), \{i, 1, \text{Anum}\}\right]$$

In[11237]:=

```
Do[Aktot〚i〛 = AUk〚i〛 + ALk〚i〛 /. cu → calist〚8〛, {i, 1, Anum}]
```

### Check solution conserves CO2

#### Find average ci and cc in each individual areole

In[11238]:=

```
cikM = avgc /. sol〚8〛 /. cu → calist〚8〛;
cckM = cikM - Aksol / gm;
```

In[11240]:=

```
AvjkMcc = Table[0, Length[cckM]];
```

#### Find A for each areole based on avg cc and Av Farquhar model (should match Ak as used avg cc to drive areole model)

In[11241]:=

```
Do[AvjkMcc〚i〛 = 10^6 Min[Av, Aj] /. cc → cckM [[i]], {i, 1, Length[cckM]}]
(* areole scale Farquhar model *)
```

#### Find totals at leaf level for different representations of total A

In[11242]:=

```
10^6 Total[Aksol] / Anum (* Areole  solutions for Ak *)
```

Out[11242]=

```
22.5055
```

In[11243]:=

```
10^6 Total[Aktot] (* Sum upper and lower CO2 fluxes for each areole *)
```

Out[11243]=

```
22.5055
```

In[11244]:=

```
Total[AvjkMcc] / Anum
 (* Areole scale Farquahr model mean, should be exactly Aktot *)
```

Out[11244]=

```
22.5055
```

In[11245]:=

```
10^6 Av /. cc → Total[cckM] / Anum
   (* Farquhar model inverted at leaf scale based on average areole mean ci *)
```

Out[11245]=

```
26.5121
```

#### Check upper and lower individual areole fluxes of CO2: ‘LFA’ is total absolute fluxes from lower surface as index of how out of EQ ind areoles are.

In[11246]:=

```
AUksol = Table[0, Anum];
ALksol = Table[0, Anum];
Do[AUksol〚i〛 = gdisc〚i〛/1.6 (cu - ciUk〚i〛) /. cu → calist〚8〛, {i, 1, Anum}];
Do[ALksol〚i〛 = gdiscl〚i〛/1.6 (clow - ciLk〚i〛), {i, 1, Anum}];
AUksol 10^6 Anum;
ALksol 10^6 Anum;
(AUksol + ALksol) 10^6 Anum;
Total[ALksol] (* Expected value zero *)
LFA = Total[Abs[ALksol]] 10^6
```

Out[11253]=

$6.24687 \times 10^{-21}$

Out[11254]=

1.88783

In[11255]:=

```
LFAErr = 100 LFA / (Total[(AUksol + ALksol)] 10^6 )
```

Out[11255]=

8.38829

---

### Find Ohmic Equivalent terms as observed by gas exchange

In[11256]:=

```
AkGT = Total[Aktot];
(* Gas ex measures total CO2 flux into leaf: for some experiments lower
   is net zero aso thia represents total CO2 into upper surface *)
```

#### Ohmic model ci,u based on observed upper surface gx (AkGT, gsu)

In[11257]:=

```
Ocui = cu - 1.6 AkGT / gsu /. cu → calist〚8〛
```

Out[11257]=

0.000339986

#### Ohmic ci,l based on zero lower net flux

In[11258]:=

```
Ocli = clow ;(* Ohmic lower ci*)
```

#### Delta ci from Ohmic models

In[11259]:=

```
Odci = Ocui - Ocli; (*Ohmic delta ci through leaf*)
```

#### Find Ohmic gias in water units from Parkhurst model of ci with uptake from one surface

In[11260]:=

```
ORiasc = 2 Odci / AkGT (* Ohmic IAS Res to co2 based on Parkhurst idea that for
    homogeneous uptake through thickness avg co2 mol travels half distance *)
```

Out[11260]=

```
0.672543
```

In[11261]:=

```
Ogiasc = 1 / ORiasc (* compare to giasc *)
```

Out[11261]=

```
1.48689
```

In[11262]:=

```
ORias = ORiasc / 1.6 (* Ohmic IAS Res to H2O*)
```

Out[11262]=

```
0.42034
```

In[11263]:=

```
Ogias = 1 / ORias (* Ohmic gias for water, compare to gias *)
```

Out[11263]=

```
2.37903
```

In[11264]:=

```
Oavgci = Ocui - AkGT / (3 Ogiasc)
```

Out[11264]=

```
0.000334941
```

#### Ohmic average ci and cui computed using ‘true’ reference giasc

#### State 1 only: Set giascref value to current giasc

In[11265]:=

```
OgiascRef = If[State == 1, Ogiasc, OgiascRef] (* Set ref value for remaining sims *)
```

Out[11265]=

```
1.48689
```

In[11266]:=

```
OcuiCor = clow + AkGT / (2 OgiascRef)
    (* Ohmic upper ci 'corrected' for unsat with reference state Ogiasc *)
```

Out[11266]=

```
0.000339986
```

In[11267]:=

```
OavgciRef = Ocui - AkGT / (3 OgiascRef)
    (* Ohmic avg ci using a giascref measured in first state and assumed
      constant - but if mde this correction would also correct cui, as below *)
```

Out[11267]=

```
0.000334941
```

In[11268]:=

```
OavgciCor = OcuiCor - AkGT / (3 OgiascRef)
    (* Ohmic avg ci 'corrected' for unsat with reference state giasc *)
```

Out[11268]=

```
0.000334941
```

#### Areole (true) ci measures and aggregates (mean across areoles ))

In[11269]:=

```
ciukM = Total[ciUk] / Anum;
```

In[11270]:=

```
cilkM = Total[ciLk] / Anum;
```

In[11271]:=

```
McckM = Total[cckM] / Anum ;(* mean of cc's across areoles *)
```

In[11272]:=

```
McikM = Total[cikM] / Anum; (* mean of average ci's across areoles *)
```

In[11273]:=

```
dcikM = Total[dcik] / Anum; (* average dci across all areoles *)
```

In[11274]:=

```
Mgmk = AkGT / (McikM - McckM)
```

Out[11274]=

```
0.2
```

In[11275]:=

```
Mgiasck = AkGT / (3 (ciukM - McikM))
```

Out[11275]=

```
1.57031
```

In[11276]:=

```
MgmkErr = (gm - Mgmk) / gm;
MgiasckErr = (giasc - Mgiasck) / giasc;
```

#### Inverse modeling of Ohmic avg ci, ciu, cc from true FM fed A averaged across leaf surface and true gm, giasc compared to areole mean quantities: Expected to hold for all sims (Check) as products of areole specific properties with constants (gm, giasc) should be well-behaved.

In[11278]:=

```
MccAvj = cc /. FindRoot[AkGT == Min[Av, Aj], {cc, McckM}]
```

Out[11278]=

```
0.000220111
```

In[11279]:=

```
MciAvj = MccAvj + AkGT / gm
```

Out[11279]=

```
0.000332638
```

In[11280]:=

```
MciAVJErr = 100 (McikM - MciAvj) / McikM
```

Out[11280]=

```
0.0587378
```

In[11281]:=

```
MciuAvj = MciAvj + AkGT / (3 giasc)
```

Out[11281]=

```
0.000337416
```

In[11282]:=

```
MciuAvjErr = 100 (ciukM - MciuAvj) / ciukM
```

Out[11282]=

```
0.0579066
```

#### Ohmic gm inference based on current observed gias,c AkGT and inverted FM to get Ohmic cc (MccAv)

In[11283]:=

```
Ogm = AkGT / (Oavgci - MccAvj) (* Allows giasc to change in reponse to info about
   dci from zero net lower flux and so absorb error: expect compensates *)
```

Out[11283]=

```
0.19599
```

#### Ohmic gm from Ocui and gias,c corrected back to ref state

In[11284]:=

```
OgmRef = AkGT / (OavgciRef - MccAvj) (* using ref state from
   first run should lead to large errors as distribution changes *)
```

Out[11284]=

```
0.19599
```

#### Ohmic gm from cui walked up from cL and gias,c corrected back to ref state

In[11285]:=

```
OgmCor = AkGT / (OavgciCor - MccAvj)
```

Out[11285]=

```
0.19599
```

#### Ohmic errors relative to true areole means: This comparison is valid if areole means behave well above

In[11286]:=

```
ciAvgRefErr = 100 (MciAvj - OavgciRef) / MciAvj
   (* Percent error of average ci walked down from Ociu and ref giasc *)
```

Out[11286]=

```
-0.692138
```

In[11287]:=

```
ciAvgCorErr = 100 (MciAvj - OavgciCor) / MciAvj
   (* Percent error of average ci walked down from OciuCor and ref giasc *)
```

Out[11287]=

```
-0.692138
```

In[11288]:=

```
ciUErr = 100 (ciukM - Ocui) / ciukM
   (* Percent error of upper ci calculated gas ex vs true areole mean value *)
```

Out[11288]=

```
-0.703424
```

In[11289]:=

```
ciLErr = 100 (cilkM - Ocli) / cilkM
```

Out[11289]=

```
-0.597015
```

In[11290]:=

```
ciUCorErr =
 100 (ciukM - OcuiCor) / ciukM (* Error in ciu walked up from clow with giascref *)
```

Out[11290]=

```
-0.703424
```

In[11291]:=

```
gsuErr = 100 (gsu - (1.6 AkGT / (cu - MciuAvj))) / gsu /.
  cu → calist〚8〛 (* Percent error in gsu relative to value that gives correct
    Fm expected value in OHmic calculation: gsu is true average for surface,
   but as it is variable at areole level and A is too so the ratio of the
    averages misbehaves. Suppressing as not sure makes sense to show? *)
```

Out[11291]=

```
4.107
```

In[11292]:=

```
gsuCorErr =
 100 (gsu - (1.6 AkGT / (cu - OcuiCor))) / gsu /. cu → calist〚8〛 (*error in inferenece
    of gsu based on correcting from lower surface with ref giasc *)
```

Out[11292]=

$5.55105 \times 10^{-14}$

In[11293]:=

```
NOdci = Odci / dcikM (* cui-clow relative to true mean areole dci *)
```

Out[11293]=

1.0561

In[11294]:=

```
OgmErr = 100 (gm - Ogm) / gm
```

Out[11294]=

2.00498

In[11295]:=

```
OgmRefErr = 100 (gm - OgmRef) / gm
```

Out[11295]=

2.00498

In[11296]:=

```
OgmCorErr = 100 (gm - OgmCor) / gm
```

Out[11296]=

2.00498

In[11297]:=

```
OgiascErr = 100 (giasc - Ogiasc) / giasc;
```

#### Plot A/ci results

In[11298]:=

```
fmcc = 10^-6 Table[10 i, {i, 1, 40}];
```

In[11299]:=

```
fmA = Table[0, Length[fmcc]];
```

In[11300]:=

```
Length[fmA]
```

Out[11300]=

40

In[11301]:=

```
Length
```

Out[11301]=

Length

In[11302]:=

```
Do[fmA〚i〛 = Min[Av, Aj] /. cc → fmcc〚i〛, {i, 1, Length[fmcc]}]
```

In[11303]:=

```
N[fmA]
```

Out[11303]=

{$-0.0000125$, $-7.5 \times 10^{-6}$, $-3.40909 \times 10^{-6}$, 0., $1.96162 \times 10^{-6}$, $3.84776 \times 10^{-6}$,
$5.66269 \times 10^{-6}$, $7.41038 \times 10^{-6}$, $9.09449 \times 10^{-6}$, 0.0000107184, 0.0000122854,
0.0000137983, 0.0000152598, 0.0000166727, 0.0000179348, 0.00001875, 0.0000195,
0.0000201923, 0.0000208333, 0.0000214286, 0.0000219828, 0.0000225, 0.0000229839,
0.0000234375, 0.0000238636, 0.0000242647, 0.0000246429, 0.000025, 0.0000253378,
0.0000256579, 0.0000259615, 0.00002625, 0.0000265244, 0.0000267857,
0.0000270349, 0.0000272727, 0.0000275, 0.0000277174, 0.0000279255, 0.000028125}

In[11304]:=

```
fmAcc = Transpose[{fmcc, fmA}];
fmAccP = ListPlot[fmAcc, PlotStyle → Black, Joined → True]
 (* True Farquhar model A/ci relation at areole scale *)
```

Out[11305]=

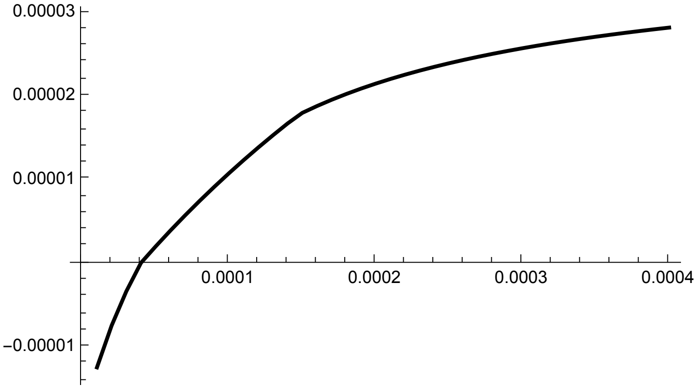


In[11306]:=

```
OciavgP = ListPlot[{{Oavgci, AkGT}}, PlotStyle → Purple]; (* find avg ci
 from PM and walking down from ciu using giasc from current state *)
```

In[11307]:=

```
OciavgPref = ListPlot[{{OavgciRef, AkGT}}, PlotStyle → Red];
(* find avg ci from PM and walking down from ciu using
 a giascref from ref state and assuming does not change. *)
```

In[11308]:=

```
OavgciPCor = ListPlot[{{OavgciCor, AkGT}}, PlotStyle → Magenta];
```

In[11309]:=

```
OcuiCorP = ListPlot[{{OcuiCor, AkGT}}, PlotStyle → Orange];
(* find ciu from PM and walking up from cil using giasc,ref from ref state. *)
```

In[11310]:=

```
OcuiP = ListPlot[{{Ocui, AkGT}}, PlotStyle → Blue]; (* gas x cui *)
```

In[11311]:=

```
McckMP = ListPlot[{{McckM, AkGT}}, PlotStyle → Green];
(* Measured A vs actual mean areole average ci*)
```

In[11312]:=

```
MccAvP = ListPlot[{{MccAv, AkGT}}, PlotStyle → Black];
(* Measured A vs FM Av inverse ci*)
```

In[11313]:=

```
Show[MccAvP, McckMP]
```

Out[11313]=

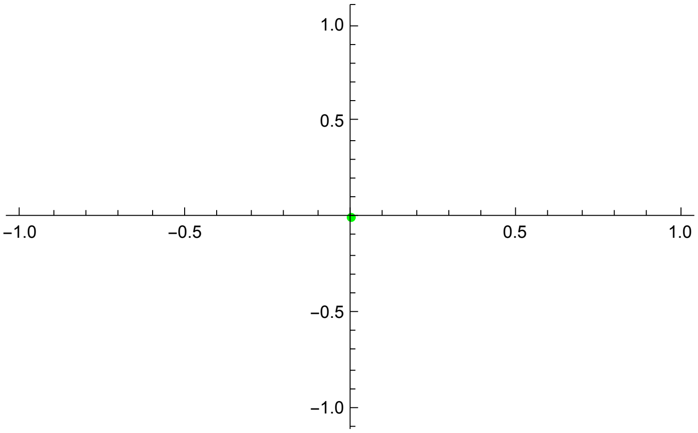


In[11314]:=

```
Show[fmAccP, OciavgP, OciavgPref, OcuiCorP, OcuiP, OavgciPCor, MccAvP]
```

Out[11314]=

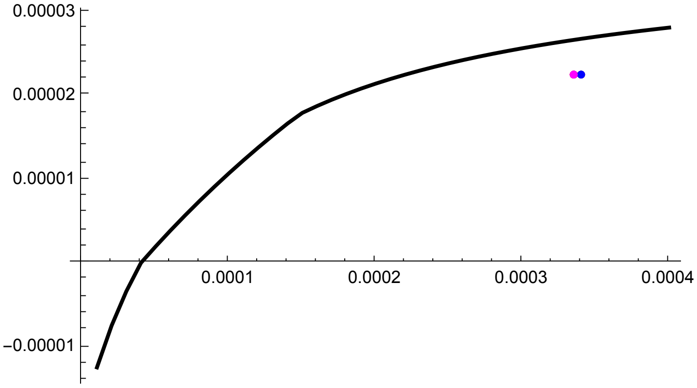


#### Scaled A/ci curves at areole scale: ‘acik’ is areole avg ci and A from solution so should follow FM; aciUk is ciU vs sum of upper and lower fluxes (should be equal to Aksol) but will show deviation from FM to extent lower fluxes non-zero.

In[11315]:=

```
Acik = Transpose[{10^6 cikM, 10^6 Aksol}];
AciUk = Transpose[{10^6 ciUk, 10^6 Anum Aktot}];
AUciUk = Transpose[{10^6 ciUk, 10^6 Anum AUksol}];
```

In[11318]:=

```
AcikP = ListPlot[Acik, PlotStyle → {Red, Thick}];
```

In[11319]:=

```
AciUkP = ListPlot[AciUk, PlotStyle → {Blue, Thick}];
```

In[11320]:=

```
AUciUkP = ListPlot[AUciUk,  PlotStyle → {Magenta, Thick}];
```

In[11321]:=

```
scfmAci = Transpose[{10^6 fmcc, 10^6 fmA}];
scfmAciP = ListPlot[scfmAci, PlotStyle → {Black, Thick}, Joined → True];
(* True Farquhar model A/ci relation at areole scale *)
```

In[11323]:=

```
scOciavgPref = ListPlot[{{10^6 OavgciRef, 10^6 AkGT}},
   PlotStyle → Red, PlotMarkers → "OpenMarkers"]; (* find avg ci
 from PM and walking down from ciu using a giasc from ref state  *)
```

In[11324]:=

```
scOcuiP = ListPlot[{{10^6 Ocui, 10^6 AkGT}},
   PlotStyle → Blue, PlotMarkers → "OpenMarkers"]; (* gas x cui *)
```

In[11325]:=

```
Show[scfmAciP, AUciUkP, AciUkP, AcikP, scOcuiP,
 scOciavgPref, PlotRange → All, AxesOrigin → {0, 0},
 AxesStyle → Directive[Black, 28], ImageSize → 600, AspectRatio → 1]
```

Out[11325]=

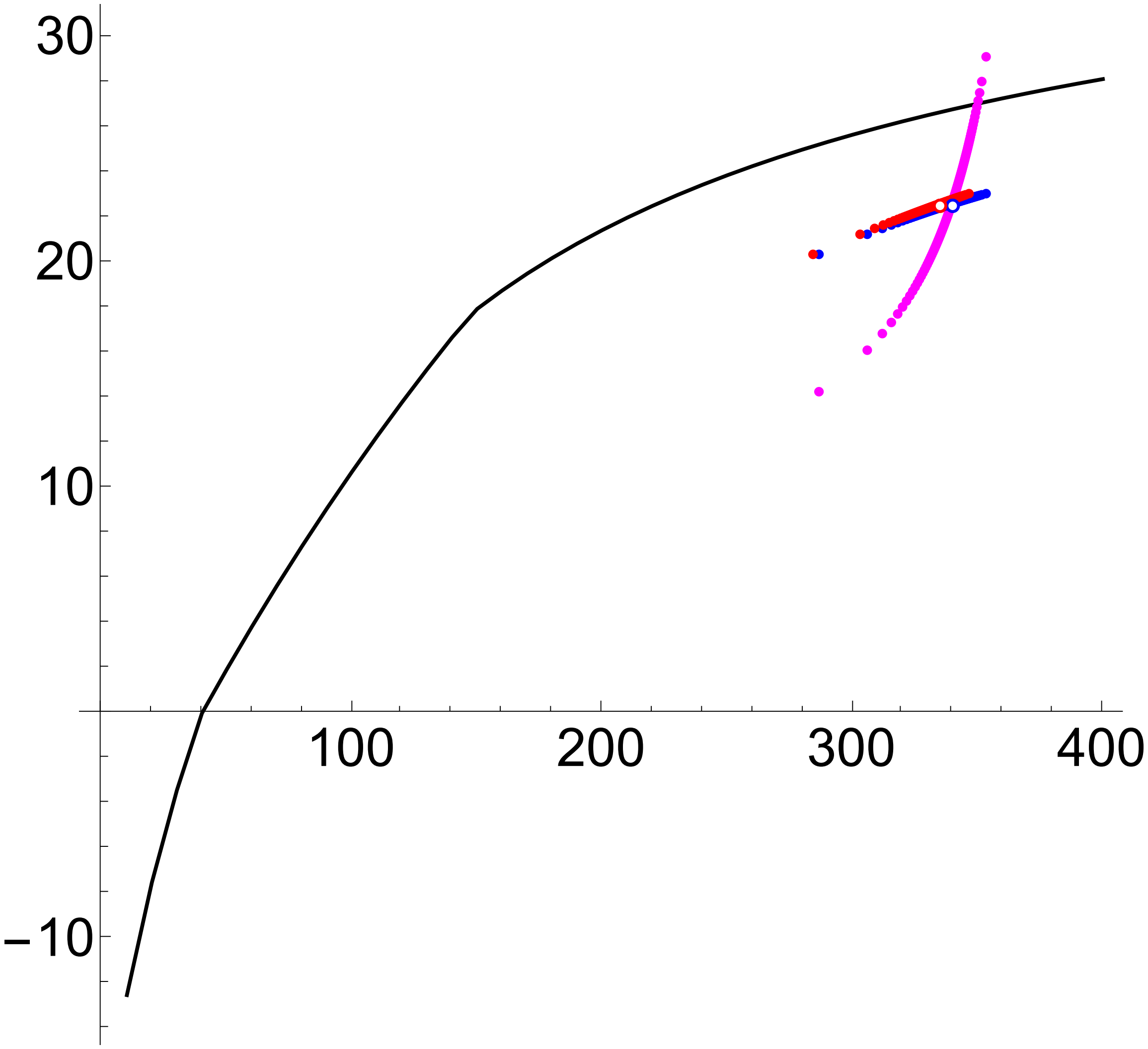


#### Build A Oci_avg curve from all solutions

In[11326]:=

```
sol〚1〛;
```

In[11327]:=

```
AllOcui = Table[0, Length[calist]];
AllOavgci = Table[0, Length[calist]];
AllAkGT = Table[0, Length[calist]];
```

In[11330]:=

```
Do[ca = calist〚j〛;
 Aksol = Ak /. sol〚j〛 /. cu → calist〚j〛;
 fcsol = fc /. sol〚j〛 /. cu → calist〚j〛;
 ciUk = fcsol /. z → 0 /. cu → calist〚j〛;
 ciLk = fcsol /. z → L /. cu → calist〚j〛;
 clow = cl /. sol〚j〛 /. cu → calist〚j〛;
 AkGT = Total[Aksol] / Anum;
 Ocui = cu - 1.6 AkGT / gsu (* Ohmic upper ci*) /. cu → calist〚j〛;
 Oavgci = Ocui - AkGT / (3 Ogiasc);
 AllOcui〚j〛 = Ocui;
 AllOavgci〚j〛 = Oavgci;
 AllAkGT〚j〛 = AkGT;
 OAciu = Transpose[{AllOcui, AllAkGT}];
 OAciavg = Transpose[{AllOavgci, AllAkGT}], {j, 1, Length[calist]}]
```

In[11331]:=

```
OAciavgP = ListPlot[OAciavg, PlotStyle → Red, Joined → True];
(* State 1 ref curve avg ci PM model and gasx cui *)
OAciuP = ListPlot[OAciu, PlotStyle → Blue, Joined → True];
(* State 1 ref curve gasx cui *)
```

Black line is Farquhar model and areole scale true relation, Red is gas ex A/ci based on Ohmic ci_avg using Ogiasc, Blue is Ohmic A/ciu.

In[11333]:=

```
Show[OAciuP, fmAccP, OAciavgP, PlotRange → All]
```

Out[11333]=

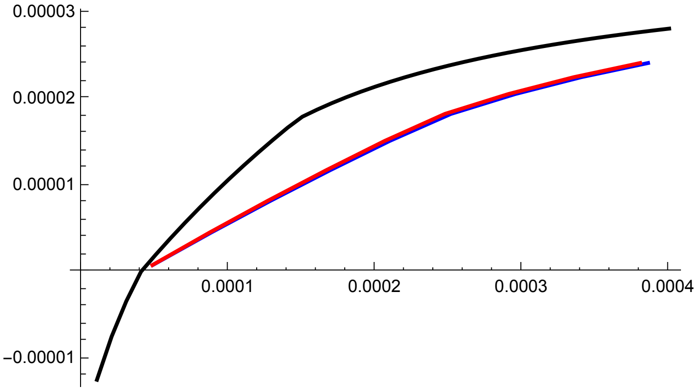



In[11334]:=

```
Egs = gsu;
```

#### Accumulate Plots: avgciAciP and ciAciP are state 1 ref curves

In[11335]:=

```
ToExpression["OAciavgP" <> ToString[Evaluate[State]] <> " = OAciavgP "];
(* Aci curve from state of choice RED *)
ToExpression["OAciuP" <> ToString[Evaluate[State]] <> " = OAciuP "];
(* Aciu curve from state of choice BLUE *)
ToExpression["fmAccP" <> ToString[Evaluate[State]] <> " = fmAccP "];
(* Aci curve Farquhar model for kth areole ci, BLACK *)
ToExpression["OciavgPref" <> ToString[Evaluate[State]] <> " = OciavgPref "];
(* Point data: A vs Ohmic(gas ex) avg ci calculated by Parkhurst
   model from Ocui and assuming giascref from state 1, RED *)
ToExpression["OciavgP" <> ToString[Evaluate[State]] <> " = OciavgP "];
(*Point data: A vs  Ohmic (gas ex) avg ci calculated
   by Parkhurst model all current state measurements, PURPLE *)
ToExpression["OavgciPCor" <> ToString[Evaluate[State]] <> " = OavgciPCor "];
(* Point data: A vs Ohmic(gas ex) avg ci calculated by Parkhurst
   model from OcuiCor and  giascref from state 1, MAGENTA *)
ToExpression["OcuiCorP" <> ToString[Evaluate[State]] <> " = OcuiCorP "]; (* Point
 data: A vs Ohmic (gas ex) upper  ci from giasc walking up from clow, Orange *)
ToExpression["OcuiP" <> ToString[Evaluate[State]] <> " = OcuiP "];
(*Point data: A vs  Ohmic (gas ex) upper  ci, BLUE *)
ToExpression["McckMP" <> ToString[Evaluate[State]] <> " = McckMP "];
(*Point data: A vs true mean areole avg ci, GREEN *)
ToExpression["MccAvP" <> ToString[Evaluate[State]] <> " = MccAvP "];
(*Point data: A vs FM Av inverse ci, BLACK *)
ToExpression["p" <> ToString[Evaluate[State]] <> " = p "];
(* Upper pdf distribution gs *)
ToExpression["pd" <> ToString[Evaluate[State]] <> " = pd "];
(* Lower pdf distribution gs *)
ToExpression["pu" <> ToString[Evaluate[State]] <> " = pu "];
(* Upper areole distribution gs *)
ToExpression["pl" <> ToString[Evaluate[State]] <> " = pl "];
(* Lower areole distribution gs *)
ToExpression["pT" <> ToString[Evaluate[State]] <> " = pT "];
(* Total areole distribution added in parallel gs
 for water loss CO2 gain  and not for inert gas transit *)
```

In[11378]:=

```
State = 2;
align = alignlist⟦State⟧;
(* set alighment to 1 for upper low matched to lower low gs,
or 0 for upper low matched to lower high gs *)
(* number of areoles *)
```

In[11380]:=

```
ToExpression["ɣu=" <> "Dsu" <> ToString[Evaluate[State]]]
```

Out[11380]=

$$1.32981\, e^{-22.2222\,(-0.65+x)^2} + 1.32981\, e^{-22.2222\,(-0.5+x)^2}$$

In[11381]:=

```
ToExpression["ɣl=" <> "Dsl" <> ToString[Evaluate[State]]]
```

Out[11381]=

$$1.32981\, e^{-22.2222\,(-0.65+x)^2} + 1.32981\, e^{-22.2222\,(-0.5+x)^2}$$

#### Find normalization condition: Laisk eq 4 such that y axis is proportion of all stomata/leaf area characterized by that conductance value given by the x axis

In[11382]:=

$$\text{norm} = \text{Re}\left[\int_0^\infty \gamma u \, dx\right]$$

Out[11382]=

0.999782

In[11383]:=

$$\gamma un = \gamma u / \text{norm}$$

Out[11383]=

$$1.00022 \left(1.32981\, e^{-22.2222\,(-0.65+x)^2} + 1.32981\, e^{-22.2222\,(-0.5+x)^2}\right)$$

In[11384]:=

$$\text{Re}\left[\int_0^\infty \gamma un \, dx\right]$$

Out[11384]=

1.

In[11385]:=

```
p = Plot[ɣun, {x, 0, xrange}, PlotRange → All, PlotStyle → {clist〚State〛, Thick}]
```

Out[11385]=

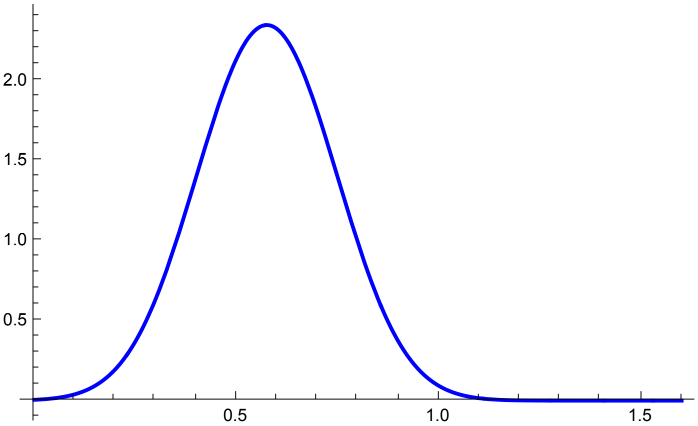


##### What is the mean values of this distribution of conductances?

In[11386]:=

$$\text{gsu} = \text{Re}\left[\int_0^\infty \gamma\text{un}\; x\, dx\right]$$

Out[11386]=

0.575134

#### Total Conductance two sides plus $\gamma$m (inert gas experiment): find apparent gias from inert gas experiment

##### Try to discretize gs; first find the bounding gs values from low to high that describe equal fractions of leaf area

In[11387]:=

```
Clear[y]
```

In[11388]:=

```
gint = Table[0, Anum];
```

In[11389]:=

```
areole = Table[0, Anum];
```

In[11390]:=

$$\text{Do}\Big[\text{sol} = \text{NSolve}\left[\int_0^y \gamma\text{un}\, dx == i / \text{Anum},\, y,\, \text{Reals}\right];$$

```
 areole〚i〛 = i / Anum - (i - 1) / Anum;
 y = y /. sol;
 gint〚i〛 = y〚1〛;
 Clear[y], {i, 1, Anum - 1}]
```

In[11391]:=

$$\textbf{SolL} = \textbf{NSolve}\left[\int_0^y \gamma\text{un}\, dx == .99999,\ y,\ \text{Reals}\right]$$

Out[11391]=

$$\{\{y \to 1.26641\}\}$$

In[11392]:=

```
yL = y /. SolL
```

Out[11392]=

```
{1.26641}
```

In[11393]:=

```
gint〚Anum〛 = yL〚1〛
```

Out[11393]=

```
1.26641
```

#### Find the average value of gs for each of these intervals

In[11394]:=

```
gdisc = Table[0, Length[gint]];
```

In[11395]:=

$$\text{gdisc}[\![1]\!] = \text{Re}\left[\int_0^{\text{gint}[\![1]\!]} \gamma\text{un}\, x\, dx\right]$$

Out[11395]=

```
0.00139561
```

In[11396]:=

$$\text{Do}\left[\text{gdisc}[\![i]\!] = \text{Re}\left[\int_{\text{gint}[\![i-1]\!]}^{\text{gint}[\![i]\!]} \gamma\text{un}\, x\, dx\right],\ \{i,\ 2,\ \text{Anum}\}\right]$$

#### gdisc are the average conductances for each equal area patch of areole (1/L): sum them up to find the global average (equal weights add to 1)

In[11397]:=

$$\sum_{i=1}^{\text{Anum}} \text{gdisc}[\![i]\!]$$

Out[11397]=

```
0.575121
```

### Lower surface

#### Find normalization condition: Laisk eq 4 such that y axis is proportion of all stomata/leaf area characterized by that conductance value given by the x axis

In[11398]:=

$$\text{norm} = \text{Re}\left[\int_0^\infty \gamma l \, dx\right]$$

Out[11398]=

0.999782

In[11399]:=

$$\gamma ln = \gamma l / \text{norm}$$

Out[11399]=

$$1.00022 \left(1.32981\, e^{-22.2222\,(-0.65+x)^2} + 1.32981\, e^{-22.2222\,(-0.5+x)^2}\right)$$

In[11400]:=

$$\text{Re}\left[\int_0^\infty \gamma ln \, dx\right]$$

Out[11400]=

1.

In[11401]:=

```
pd = Plot[-γln, {x, 0, xrange}, PlotStyle → {clist〚State〛, Thick}, PlotRange → All]
```

Out[11401]=

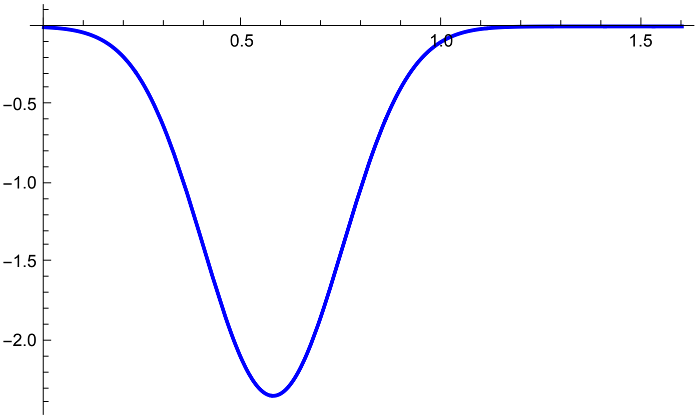



#### What is the mean values of this distribution of conductances?

In[11402]:=

$$\text{gsl} = \text{Re}\left[\int_0^\infty \gamma ln \, x \, dx\right]$$

Out[11402]=

0.575134

#### Try to discretize gs; first find the bounding gs values from low to high that describe equal fractions of leaf area

In[11403]:=

```
Clear[y]
```

In[11404]:=

```
gintl = Table[0, Anum];
```

In[11405]:=

```
areole = Table[0, Anum];
```

In[11406]:=

$$\text{Do}\Big[\text{sol} = \text{NSolve}\Big[\int_0^y \gamma\text{ln}\, dx == i / \text{Anum}, y, \text{Reals}\Big];$$

```
areole〚i〛 = i / Anum - (i - 1) / Anum;
y = y /. sol;
gintl〚i〛 = y〚1〛;
Clear[y], {i, 1, Anum - 1}]
```

In[11407]:=

$$\text{SolL} = \text{NSolve}\Big[\int_0^y \gamma\text{ln}\, dx == .99999, y, \text{Reals}\Big]$$

Out[11407]=

```
{{y → 1.26641}}
```

In[11408]:=

```
yL = y /. SolL
```

Out[11408]=

```
{1.26641}
```

In[11409]:=

```
gintl〚Anum〛 = yL〚1〛
```

Out[11409]=

```
1.26641
```

#### Find the average value of gs for each of these intervals

In[11410]:=

```
gdiscL = Table[0, Length[gint]];
```

In[11411]:=

```
gdiscl = Table[0, Length[gint]];
```

In[11412]:=

$$\text{gdiscL}[\![1]\!] = \text{Re}\Big[\int_0^{\text{gintl}[\![1]\!]} \gamma\text{ln}\, x\, dx\Big]$$

Out[11412]=

```
0.00139561
```

In[11413]:=

$$\text{Do}\Big[\text{gdiscL}[\![i]\!] = \text{Re}\Big[\int_{\text{gintl}[\![i-1]\!]}^{\text{gintl}[\![i]\!]} \gamma\text{ln}\, x\, dx\Big], \{i, 2, \text{Anum}\}\Big]$$

gdisc are the average conductances for each equal area patch of areole (1/L): sum them up to find the global average (equal weights add to 1)

In[11414]:=

$$\sum_{i=1}^{\text{Anum}} \text{gdiscL}[\![i]\!]$$

Out[11414]=

0.575121

Both gdisc gdiscL run low to high: To invert gdiscl for unaligned, or preserve order for aligned

In[11415]:=

```
If[align ≠ 1, Do[gdiscl〚i + 1〛 = gdiscL〚Anum - i〛, {i, 0, Anum - 1}], gdiscl = gdiscL];
```

Find $\gamma$ta, the total true conductance of each areole as seen by an inert gas transiting across leaf

In[11416]:=

```
γta = Table[0, Anum];
```

In[11417]:=

$$\text{Do}\left[\gamma\text{ta}[\![i]\!] = \frac{1}{\frac{1}{\text{gdisc}[\![i]\!]} + \frac{\text{Anum}}{\gamma\text{m}} + \frac{1}{\text{gdiscl}[\![i]\!]}}, \{i, 1, \text{Anum}\}\right]$$

Sum total conductances of each areole in parallel across leaf to find total leaf conductance as for inert gas,
and also sum the stomatal (surface) conductances of each areole for each surface, and then use these to find the conventional Ohmic definition of whole leaf gm [1/gm=1/gt-1/gsu-1/gsl], gmd (as opposed to the true value, $\gamma$m):

In[11418]:=

$$\gamma\text{td} = \sum_{i=1}^{\text{Anum}} \gamma\text{ta}[\![i]\!];$$

In[11419]:=

$$\text{gsu} = \sum_{i=1}^{\text{Anum}} \text{gdisc}[\![i]\!];$$

In[11420]:=

$$\text{gsl} = \sum_{i=1}^{\text{Anum}} \text{gdiscl}[\![i]\!];$$

In[11421]:=

```
gst = 1 / (1 / gsu + 1 / gsl);
```

In[11422]:=

$$\text{gmd} = \frac{1}{\frac{1}{\gamma\text{td}} - \frac{1}{\text{gsu}} - \frac{1}{\text{gsl}}};$$

##### Plot areole by areole conductances: upper, lower total (in parallel for CO2 uptake, not inert gas transport)

In[11423]:=

```
pu = ListPlot[Anum * gdisc, PlotStyle → clist〚State〛];
```

In[11424]:=

```
pl = ListPlot[Anum * gdiscl, PlotStyle → clist〚State〛];
```

In[11425]:=

```
gdiscT = Table[0, Anum];
```

In[11426]:=

```
Do[gdiscT〚i〛 = Anum (gdisc〚i〛 + gdiscl〚i〛), {i, 1, Anum}]
```

In[11427]:=

```
pT = ListPlot[gdiscT, PlotStyle → clist〚State〛];
```

##### Describe normalized dispersion of areole conductances around mean for each surface

In[11428]:=

```
sqergsu = Table[0, Anum];
sqergsl = Table[0, Anum];
```

In[11430]:=

```
Do[sqergsu〚i〛 = (Anum gdisc〚i〛 - gsu)^2, {i, 1, Anum}]
```

In[11431]:=

```
Do[sqergsl〚i〛 = (Anum gdiscl〚i〛 - gsl)^2, {i, 1, Anum}]
```

In[11432]:=

```
RMSEU = Sqrt[Total[sqergsu] / Anum];
```

In[11433]:=

```
RMSEL = Sqrt[Total[sqergsl] / Anum];
```

In[11434]:=

```
NRMSEU = RMSEU / gsu;
NRMSEL = RMSEL / gsl;
```

---

#### Calculations of areole by areole A for Wong exp with net A from lower cuvette zero

As vcmax is scaled to whole leaf, need to solve each areole as if it were a whole leaf: gs is re-normalized to whole leaf by Anum, and when totaling Ak to find gas exchange observed value (whole leaf) divide total by Anum.

Two ways to solve:
1. For Wong exp, simultaneously fit co2 in lower cuvette ‘cl’ and all Ak subject to constraint that sum of all lower co2 fluxes “Alow’ is zero. Ak is areole assimilation, Alow and Ahigh are the co2 fluxes across lower and upper areole surfaces.
2. For cuvette with lower cl known.

Declare variables

In[11436]:=

```
Ak = Table[Symbol["A" <> ToString[i]], {i, Anum}];
```

In[11437]:=

```
Avk = Table[0, Length[Anum]];
```

In[11438]:=

```
solk = Table[0, Anum];
ciUk = Table[0, Anum];
ciLk = Table[0, Anum];
AUk = Table[0, Anum];
ALk = Table[0, Anum];
At = Table[Atot, Length[Ak]];
Aktot = Table[0, Anum];
lowA = Table[0, Anum];
highA = Table[0, Anum];
avgc = Table[0, Anum];
cck = Table[0, Anum];
fc = Table[0, Anum];
sol = Table[0, Length[calist]]
```

Out[11450]=

```
{0, 0, 0, 0, 0, 0, 0, 0, 0}
```

Create a table of areole solutions to be solved for individual Aks and cl given stomatal distributions and cu.

In[11451]:=

```
Do[fc〚i〛 = c[Anum gdisc〚i〛, Anum gdiscl〚i〛, Ak〚i〛], {i, 1, Anum}]
(* At this point Ak is a list of variables A1,A2...A100 *)
```

In[11452]:=

```
fc;
```

Find expressions from avg ci for cc,k to feed into Farquhar model to find areole specific A (Ak)

In[11453]:=

$$\text{avgc} = \frac{1}{L} \int_0^L \text{fc} \, dz;$$

In[11454]:=

```
cck = avgc - Ak / gm;
```

#### Find expressions for fluxes of CO2 from each areole as functions of Ak and cl

In[11455]:=

$$\text{lowA} = -\frac{\phi\ \text{cD}}{1.6\ \tau}\ \partial_z\ \text{fc} \ /.\ \ z \to L;$$

In[11456]:=

$$\text{highA} = -\frac{\phi\ \text{cD}}{1.6\ \tau}\ \partial_z\ \text{fc} \ /.\ \ z \to 0;$$

#### Find expressions for Farquhar model A for each areole Avk from avg ci expressions as functions of Ak and cl and start equation list with constraint all lower fluxes sum to zero

In[11457]:=

```
Avk = Av /. cc → cck;
```

In[11458]:=

```
Ajk = Aj /. cc → cck;
```

In[11459]:=

```
EQlist = Table[0, Anum + 1];
```

In[11460]:=

```
EQlist〚1〛 = Total[lowA] == 0;
```

In[11461]:=

```
EQlist;
```

#### Add equalities between Farquhar model total assimilation per areole ‘Avk’ and total flux across upper and lower surfaces ‘highA-lowA’ (note sign convention: lower out is positive)

In[11462]:=

```
Do[ EQlist〚i + 1〛 = Min[Avk〚i〛, Ajk〚i〛] == highA〚i〛 - lowA〚i〛, {i, 1, Anum}]
seeds = Table[0, Anum + 1];
```

In[11464]:=

```
seeds〚1〛 = Transpose[{cl, cu}];
```

In[11465]:=

```
Aseed = Transpose[{Ak, At}];
```

In[11466]:=

```
Do[seeds〚i + 1〛 = Aseed〚i〛, {i, 1, Anum}];
```

#### Find solution to system for areole specific Ak and cl by equating all lower fluxes to zero

#### Loop through all ca values for A/ci curve, setting cu to ca and then solving system

#### and building table of solutions for each ca.

In[11467]:=

```
seeds;
```

In[11468]:=

```
Do[ca = calist〚j〛;
 EQlistcu = EQlist /. cu → calist〚j〛;
 seedscu = seeds /. cu → calist〚j〛;
 sol〚j〛 = FindRoot[EQlistcu, seedscu,  MaxIterations → 200], {j, 1, Length[calist]}]
```

#### Pull out particular solutions at ca=400 ‘calist[[8]]’ for all areole assimilation rates ‘Ak’ and and all areole ci gradients ‘fc.’

In[11469]:=

```
Aksol = Ak /. sol〚8〛 /. cu → calist〚8〛;
```

In[11470]:=

```
fcsol = fc /. sol〚8〛 /. cu → calist〚8〛;
```

#### Find upper and lower ci cl

In[11471]:=

```
ciUk = fcsol /. z → 0 /. cu → calist〚8〛;
```

In[11472]:=

```
ciLk = fcsol /. z → L /. cu → calist〚8〛;
```

In[11473]:=

```
clow = cl /. sol〚8〛 /. cu → calist〚8〛;
```

In[11474]:=

```
dcik = (ciUk - ciLk); (* dci for each areole *)
```

#### Find areole scale fluxes (pos is inward: sum for each leaf surface and add for total A) from cu=400 sol

In[11475]:=

$$\text{Do}\left[\text{AUk}[\![i]\!] = \frac{\text{gdisc}[\![i]\!]}{1.6}\ (\text{cu} - \text{ciUk}[\![i]\!]), \{i, 1, \text{Anum}\}\right]$$

In[11476]:=

$$\text{Do}\left[\text{ALk}[\![i]\!] = \frac{\text{gdiscl}[\![i]\!]}{1.6}\ (\text{clow} - \text{ciLk}[\![i]\!]), \{i, 1, \text{Anum}\}\right]$$

In[11477]:=

```
Do[Aktot〚i〛 = AUk〚i〛 + ALk〚i〛 /. cu → calist〚8〛, {i, 1, Anum}]
```

#### Check solution conserves CO2

##### Find average ci and cc in each individual areole

In[11478]:=

```
cikM = avgc /. sol〚8〛 /. cu → calist〚8〛;
cckM = cikM - Aksol / gm;
```

In[11480]:=

```
AvjkMcc = Table[0, Length[cckM]]
```

Out[11480]=

```
{0, 0, 0, 0, 0, 0, 0, 0, 0, 0, 0, 0, 0, 0, 0, 0, 0, 0, 0, 0, 0, 0, 0, 0,
 0, 0, 0, 0, 0, 0, 0, 0, 0, 0, 0, 0, 0, 0, 0, 0, 0, 0, 0, 0, 0, 0, 0, 0, 0,
 0, 0, 0, 0, 0, 0, 0, 0, 0, 0, 0, 0, 0, 0, 0, 0, 0, 0, 0, 0, 0, 0, 0, 0, 0,
 0, 0, 0, 0, 0, 0, 0, 0, 0, 0, 0, 0, 0, 0, 0, 0, 0, 0, 0, 0, 0, 0, 0, 0, 0, 0}
```

##### Find A for each areole based on avg cc and Av Farquhar model (should match Ak as used avg cc to drive areole model)

In[11481]:=

```
Do[AvjkMcc〚i〛 = 10^6 Min[Av, Aj] /. cc → cckM [[i]], {i, 1, Length[cckM]}]
(* areole scale Farquhar model *)
```

##### Find totals at leaf level for different representations of total A

In[11482]:=

```
10^6 Total[Aksol] / Anum (* Areole  solutions for Ak *)
```

Out[11482]=

```
22.3623
```

In[11483]:=

```
10^6 Total[Aktot] (* Sum upper and lower CO2 fluxes for each areole *)
```

Out[11483]=

```
22.3623
```

In[11484]:=

```
Total[AvjkMcc] / Anum
 (* Areole scale Farquahr model mean, should be exactly Aktot *)
```

Out[11484]=

```
22.3623
```

In[11485]:=

```
10^6 Av /. cc → Total[cckM] / Anum
   (* Farquhar model inverted at leaf scale based on average areole mean ci *)
```

Out[11485]=

```
26.2232
```

##### Check upper and lower individual areole fluxes of CO2: ‘LFA’ is total absolute

##### fluxes from lower surface as index of how out of EQ ind areoles are.

In[11486]:=

```
AUksol = Table[0, Anum];
ALksol = Table[0, Anum];
Do[AUksol〚i〛 = gdisc〚i〛/1.6 (cu - ciUk〚i〛) /. cu → calist〚8〛, {i, 1, Anum}];
Do[ALksol〚i〛 = gdiscl〚i〛/1.6 (clow - ciLk〚i〛), {i, 1, Anum}];
AUksol 10^6 Anum;
ALksol 10^6 Anum;
(AUksol + ALksol) 10^6 Anum;
Total[ALksol] (* Expected value zero *)
LFA = Total[Abs[ALksol]] 10^6
```

Out[11493]=

$8.25857 \times 10^{-21}$

Out[11494]=

2.19085

In[11495]:=

```
LFAErr = 100 LFA / (Total[(AUksol + ALksol)] 10^6 )
```

Out[11495]=

9.79709

#### Find Ohmic Equivalent terms as observed by gas exchange

In[11496]:=

```
AkGT = Total[Aktot];
(* Gas ex measures total CO2 flux into leaf: for some experiments lower
   is net zero aso thia represents total CO2 into upper surface *)
```

##### Ohmic model ci,u based on observed upper surface gx (AkGT, gsu)

In[11497]:=

```
Ocui = cu - 1.6 AkGT / gsu /. cu → calist〚8〛
```

Out[11497]=

0.000337788

##### Ohmic ci,l based on zero lower net flux

In[11498]:=

```
Ocli = clow ;(* Ohmic lower ci*)
```

##### Delta ci from Ohmic models

In[11499]:=

```
Odci = Ocui - Ocli; (*Ohmic delta ci through leaf*)
```

#### Find Ohmic gias in water units from Parkhurst model of ci with uptake from one surface

In[11500]:=

```
ORiasc = 2 Odci / AkGT (* Ohmic IAS Res to co2 based on Parkhurst idea that for
    homogeneous uptake through thickness avg co2 mol travels half distance *)
```

Out[11500]=

```
0.685661
```

In[11501]:=

```
Ogiasc = 1 / ORiasc (* compare to giasc *)
```

Out[11501]=

```
1.45845
```

In[11502]:=

```
ORias = ORiasc / 1.6 (* Ohmic IAS Res to H2O*)
```

Out[11502]=

```
0.428538
```

In[11503]:=

```
Ogias = 1 / ORias (* Ohmic gias for water, compare to gias *)
```

Out[11503]=

```
2.33352
```

In[11504]:=

```
Oavgci = Ocui - AkGT / (3 Ogiasc)
```

Out[11504]=

```
0.000332677
```

#### Ohmic average ci and cui computed using ‘true’ reference giasc

#### State 1 only: Set giascref value to current giasc

In[11505]:=

```
OgiascRef = If[State == 1, Ogiasc, OgiascRef] (* Set ref value for remaining sims *)
```

Out[11505]=

```
1.48689
```

In[11506]:=

```
OcuiCor = clow + AkGT / (2 OgiascRef)
   (* Ohmic upper ci 'corrected' for unsat with reference state Ogiasc *)
```

Out[11506]=

```
0.000337641
```

In[11507]:=

```
OavgciRef = Ocui - AkGT / (3 OgiascRef)
   (* Ohmic avg ci using a giascref measured in first state and assumed
     constant - but if mde this correction would also correct cui, as below *)
```

Out[11507]=

```
0.000332774
```

In[11508]:=

```
OavgciCor = OcuiCor - AkGT / (3 OgiascRef)
    (* Ohmic avg ci 'corrected' for unsat with reference state giasc *)
```

Out[11508]=

```
0.000332628
```

#### Areole (true) ci measures and aggregates (mean across areoles ))

In[11509]:=

```
ciukM = Total[ciUk] / Anum;
```

In[11510]:=

```
cilkM = Total[ciLk] / Anum;
```

In[11511]:=

```
McckM = Total[cckM] / Anum ;(* mean of cc's across areoles *)
```

In[11512]:=

```
McikM = Total[cikM] / Anum; (* mean of average ci's across areoles *)
```

In[11513]:=

```
dcikM = Total[dcik] / Anum; (* average dci across all areoles *)
```

In[11514]:=

```
Mgmk = AkGT / (McikM - McckM)
```

Out[11514]=

```
0.2
```

In[11515]:=

```
Mgiasck = AkGT / (3 (ciukM - McikM))
```

Out[11515]=

```
1.57031
```

In[11516]:=

```
MgmkErr = (gm - Mgmk) / gm;
MgiasckErr = (giasc - Mgiasck) / giasc;
```

##### Inverse modeling of Ohmic avg ci, ciu, cc from true FM fed A averaged across leaf surface and true gm, giasc compared to areole mean quantities:<br>Expected to hold for all sims (Check) as products of areole specific properties with constants (gm, giasc) should be well-behaved.

In[11518]:=

```
MccAvj = cc /. FindRoot[AkGT == Min[Av, Aj], {cc, McckM}]
```

Out[11518]=

```
0.000217271
```

In[11519]:=

```
MciAvj = MccAvj + AkGT / gm
```

Out[11519]=

```
0.000329083
```

In[11520]:=

```
MciAVJErr = 100 (McikM - MciAvj) / McikM
```

Out[11520]=

```
0.112836
```

In[11521]:=

```
MciuAvj = MciAvj + AkGT / (3 giasc)
```

Out[11521]=

```
0.000333829
```

In[11522]:=

```
MciuAvjErr = 100 (ciukM - MciuAvj) / ciukM
```

Out[11522]=

```
0.111233
```

#### Ohmic gm inference based on current observed gias,c AkGT and inverted FM to get Ohmic cc (MccAv)

In[11523]:=

```
Ogm = AkGT / (Oavgci - MccAvj) (* Allows giasc to change in reponse to info about
   dci from zero net lower flux and so absorb error: expect compensates *)
```

Out[11523]=

```
0.193771
```

#### Ohmic gm from Ocui and gias,c corrected back to ref state

In[11524]:=

```
OgmRef = AkGT / (OavgciRef - MccAvj) (* using ref state from
   first run should lead to large errors as distribution changes *)
```

Out[11524]=

```
0.193607
```

#### Ohmic gm from cui walked up from cL and gias,c corrected back to ref state

In[11525]:=

```
OgmCor = AkGT / (OavgciCor - MccAvj)
```

Out[11525]=

```
0.193854
```

#### Ohmic errors relative to true areole means: This comparison is valid if areole means behave well above

In[11526]:=

```
ciAvgRefErr = 100 (MciAvj - OavgciRef) / MciAvj
   (* Percent error of average ci walked down from Ociu and ref giasc *)
```

Out[11526]=

```
-1.12185
```

In[11527]:=

```
ciAvgCorErr = 100 (MciAvj - OavgciCor) / MciAvj
    (* Percent error of average ci walked down from OciuCor and ref giasc *)
```

Out[11527]=

```
-1.07728
```

In[11528]:=

```
ciUErr = 100 (ciukM - Ocui) / ciukM
    (* Percent error of upper ci calculated gas ex vs true areole mean value *)
```

Out[11528]=

```
-1.07312
```

In[11529]:=

```
ciLErr = 100 (cilkM - Ocli) / cilkM
```

Out[11529]=

```
-0.929505
```

In[11530]:=

```
ciUCorErr =
 100 (ciukM - OcuiCor) / ciukM (* Error in ciu walked up from clow with giascref *)
```

Out[11530]=

```
-1.02923
```

In[11531]:=

```
gsuErr = 100 (gsu - (1.6 AkGT / (cu - MciuAvj))) / gsu /.
  cu → calist〚8〛 (* Percent error in gsu relative to value that gives correct
    Fm expected value in OHmic calculation: gsu is true average for surface,
   but as it is variable at areole level and A is too so the ratio of the
    averages misbehaves. Suppressing as not sure makes sense to show? *)
```

Out[11531]=

```
5.98169
```

In[11532]:=

```
gsuCorErr =
 100 (gsu - (1.6 AkGT / (cu - OcuiCor))) / gsu /. cu → calist〚8〛 (*error in inferenece
    of gsu based on correcting from lower surface with ref giasc *)
```

Out[11532]=

```
0.235193
```

In[11533]:=

```
NOdci = Odci / dcikM (* cui-clow relative to true mean areole dci *)
```

Out[11533]=

```
1.0767
```

In[11534]:=

```
OgmErr = 100 (gm - Ogm) / gm
```

Out[11534]=

```
3.11426
```

In[11535]:=

```
OgmRefErr = 100 (gm - OgmRef) / gm
```

Out[11535]=

```
3.19627
```

In[11536]:=

```
OgmCorErr = 100 (gm - OgmCor) / gm
```

Out[11536]=

```
3.0732
```

In[11537]:=

```
OgiascErr = 100 (giasc - Ogiasc) / giasc;
```

#### Plot A/ci results

In[11538]:=

```
fmcc = 10^-6 Table[10 i, {i, 1, 40}];
```

In[11539]:=

```
fmA = Table[0, Length[fmcc]];
```

In[11540]:=

```
Length[fmA]
```

Out[11540]=

```
40
```

In[11541]:=

```
Length
```

Out[11541]=

```
Length
```

In[11542]:=

```
Do[fmA〚i〛 = Min[Av, Aj] /. cc → fmcc〚i〛, {i, 1, Length[fmcc]}]
```

In[11543]:=

```
N[fmA]
```

Out[11543]=

{$-0.0000125$, $-7.5 \times 10^{-6}$, $-3.40909 \times 10^{-6}$, 0., $1.96162 \times 10^{-6}$, $3.84776 \times 10^{-6}$,
$5.66269 \times 10^{-6}$, $7.41038 \times 10^{-6}$, $9.09449 \times 10^{-6}$, 0.0000107184, 0.0000122854,
0.0000137983, 0.0000152598, 0.0000166727, 0.0000179348, 0.00001875, 0.0000195,
0.0000201923, 0.0000208333, 0.0000214286, 0.0000219828, 0.0000225, 0.0000229839,
0.0000234375, 0.0000238636, 0.0000242647, 0.0000246429, 0.000025, 0.0000253378,
0.0000256579, 0.0000259615, 0.00002625, 0.0000265244, 0.0000267857,
0.0000270349, 0.0000272727, 0.0000275, 0.0000277174, 0.0000279255, 0.000028125}

In[11544]:=

```
fmAcc = Transpose[{fmcc, fmA}];
fmAccP = ListPlot[fmAcc, PlotStyle → Black, Joined → True]
 (* True Farquhar model A/ci relation at areole scale *)
```

Out[11545]=

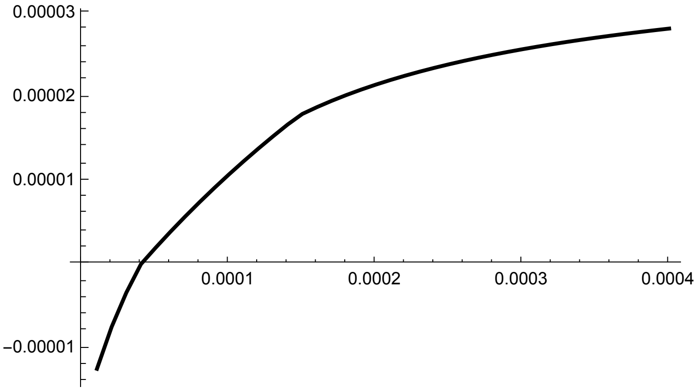


In[11546]:=

```
OciavgP = ListPlot[{{Oavgci, AkGT}}, PlotStyle → Purple]; (* find avg ci
 from PM and walking down from ciu using giasc from current state *)
```

In[11547]:=

```
OciavgPref = ListPlot[{{OavgciRef, AkGT}}, PlotStyle → Red];
(* find avg ci from PM and walking down from ciu using
 a giascref from ref state and assuming does not change. *)
```

In[11548]:=

```
OavgciPCor = ListPlot[{{OavgciCor, AkGT}}, PlotStyle → Magenta];
```

In[11549]:=

```
OcuiCorP = ListPlot[{{OcuiCor, AkGT}}, PlotStyle → Orange];
(* find ciu from PM and walking up from cil using giasc,ref from ref state. *)
```

In[11550]:=

```
OcuiP = ListPlot[{{Ocui, AkGT}}, PlotStyle → Blue]; (* gas x cui *)
```

In[11551]:=

```
McckMP = ListPlot[{{McckM, AkGT}}, PlotStyle → Green];
(* Measured A vs actual mean areole average ci*)
```

In[11552]:=

```
MccAvP = ListPlot[{{MccAv, AkGT}}, PlotStyle → Black];
(* Measured A vs FM Av inverse ci*)
```

In[11553]:=

```
Show[MccAvP, McckMP]
```

Out[11553]=

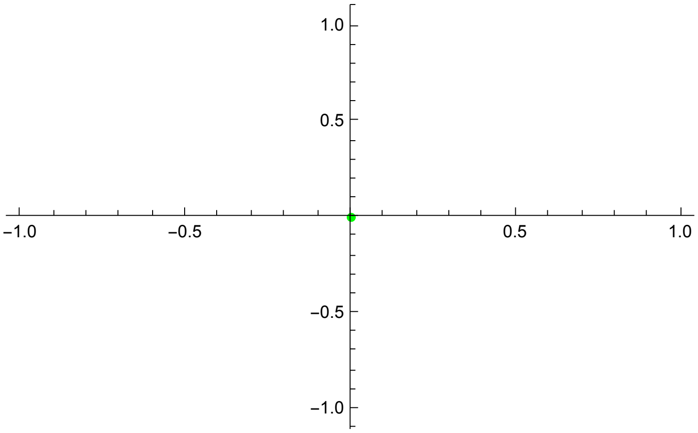


In[11554]:=

```
Show[fmAccP, OciavgP, OciavgPref, OcuiCorP, OcuiP, OavgciPCor, MccAvP]
```

Out[11554]=

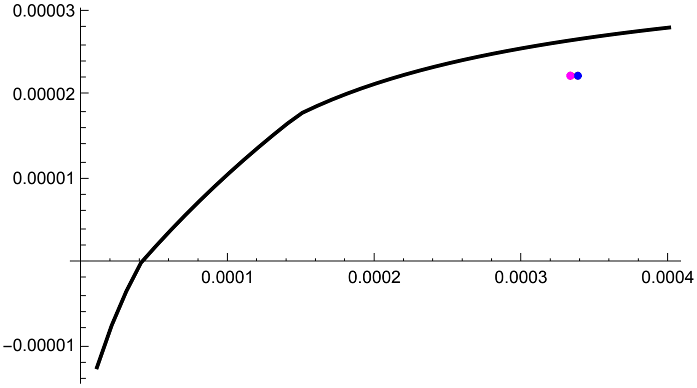


#### Scaled A/ci curves at areole scale: ‘acik’ is areole avg ci and A from solution so should follow FM; aciUk is ciU vs sum of upper and lower fluxes (should be equal to Aksol) but will show deviation from FM to extent lower fluxes non-zero.

In[11555]:=

```
Acik = Transpose[{10^6 cikM, 10^6 Aksol}];
AciUk = Transpose[{10^6 ciUk, 10^6 Anum Aktot}];
AUciUk = Transpose[{10^6 ciUk, 10^6 Anum AUksol}];
```

In[11558]:=

```
AcikP = ListPlot[Acik, PlotStyle → {Red, Thick}];
```

In[11559]:=

```
AciUkP = ListPlot[AciUk, PlotStyle → {Blue, Thick}];
```

In[11560]:=

```
AUciUkP = ListPlot[AUciUk, PlotStyle → {Magenta, Thick}];
```

In[11561]:=

```
scfmAci = Transpose[{10^6 fmcc, 10^6 fmA}];
scfmAciP = ListPlot[scfmAci, PlotStyle → {Black, Thick}, Joined → True];
(* True Farquhar model A/ci relation at areole scale *)
```

In[11563]:=

```
scOciavgPref = ListPlot[{{10^6 OavgciRef, 10^6 AkGT}},
   PlotStyle → Red, PlotMarkers → "OpenMarkers"]; (* find avg ci
 from PM and walking down from ciu using a giasc from ref state  *)
```

In[11564]:=

```
scOcuiP = ListPlot[{{10^6 Ocui, 10^6 AkGT}},
   PlotStyle → Blue, PlotMarkers → "OpenMarkers"]; (* gas x cui *)
```

In[11565]:=

```
Show[scfmAciP, AUciUkP, AciUkP, AcikP, scOcuiP,
 scOciavgPref, PlotRange → All, AxesOrigin → {0, 0},
 AxesStyle → Directive[Black, 28], ImageSize → 600, AspectRatio → 1]
```

Out[11565]=

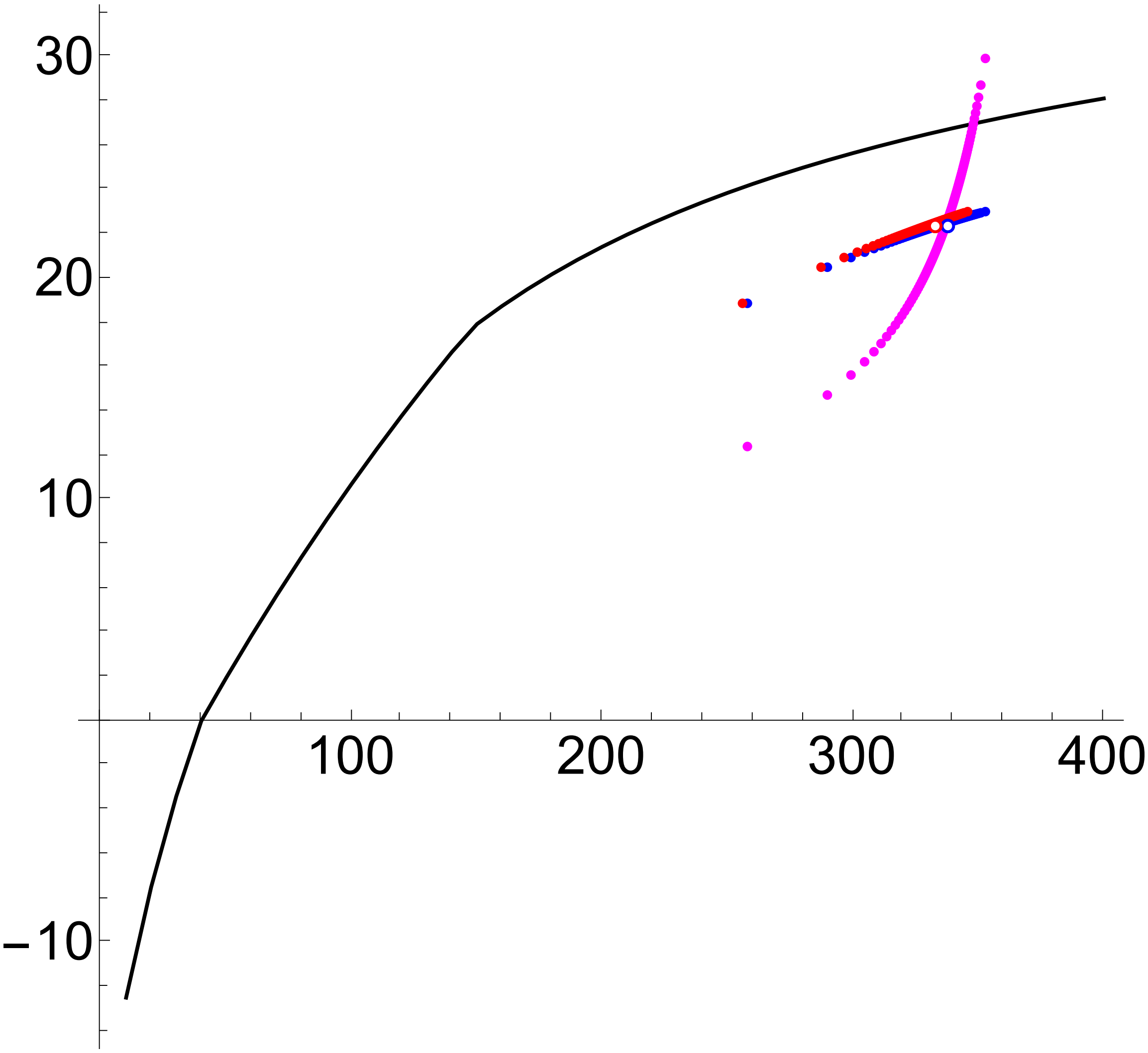

#### Build A Oci_avg curve from all solutions

In[11566]:=

```
sol〚1〛;
```

In[11567]:=

```
AllOcui = Table[0, Length[calist]];
AllOavgci = Table[0, Length[calist]];
AllAkGT = Table[0, Length[calist]];
```

In[11570]:=

```
Do[ca = calist〚j〛;
 Aksol = Ak /. sol〚j〛 /. cu → calist〚j〛;
 fcsol = fc /. sol〚j〛 /. cu → calist〚j〛;
 ciUk = fcsol /. z → 0 /. cu → calist〚j〛;
 ciLk = fcsol /. z → L /. cu → calist〚j〛;
 clow = cl /. sol〚j〛 /. cu → calist〚j〛;
 AkGT = Total[Aksol] / Anum;
 Ocui = cu - 1.6 AkGT / gsu (* Ohmic upper ci*) /. cu → calist〚j〛;
 Oavgci = Ocui - AkGT / (3 Ogiasc);
 AllOcui〚j〛 = Ocui;
 AllOavgci〚j〛 = Oavgci;
 AllAkGT〚j〛 = AkGT;
 OAciu = Transpose[{AllOcui, AllAkGT}];
 OAciavg = Transpose[{AllOavgci, AllAkGT}], {j, 1, Length[calist]}]
```

In[11571]:=

```
OAciavgP = ListPlot[OAciavg, PlotStyle → Red, Joined → True];
(* State 1 ref curve avg ci PM model and gasx cui *)
OAciuP = ListPlot[OAciu, PlotStyle → Blue, Joined → True];
(* State 1 ref curve gasx cui *)
```

#### Black line is Farquhar model and areole scale true relation, Red is gas ex A/ci based on Ohmic ci_avg using Ogiasc, Blue is Ohmic A/ciu.

In[11573]:=

```
Show[OAciuP, fmAccP, OAciavgP, PlotRange → All]
```

Out[11573]=

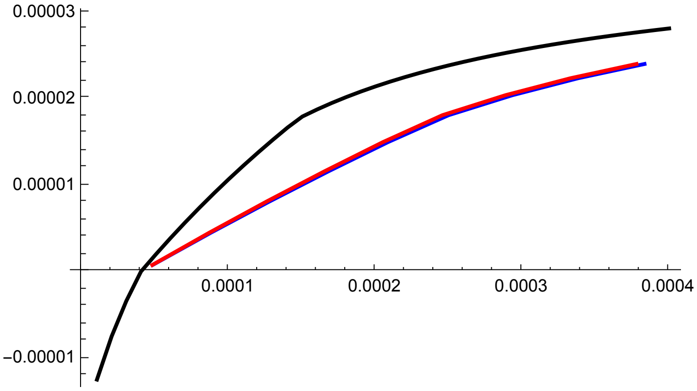


In[11574]:=

```
Egs = gsu;
```

#### Accumulate Plots: avgciAciP and ciAciP are state 1 ref curves

In[11575]:=

```
ToExpression["OAciavgP" <> ToString[Evaluate[State]] <> " = OAciavgP "];
(* Aci curve from state of choice RED *)
ToExpression["OAciuP" <> ToString[Evaluate[State]] <> " = OAciuP "];
(* Aciu curve from state of choice BLUE *)
ToExpression["fmAccP" <> ToString[Evaluate[State]] <> " = fmAccP "];
(* Aci curve Farquhar model for kth areole ci, BLACK *)
ToExpression["OciavgPref" <> ToString[Evaluate[State]] <> " = OciavgPref "];
(* Point data: A vs Ohmic(gas ex) avg ci calculated by Parkhurst
   model from Ocui and assuming giascref from state 1, RED *)
ToExpression["OciavgP" <> ToString[Evaluate[State]] <> " = OciavgP "];
(*Point data: A vs  Ohmic (gas ex) avg ci calculated
   by Parkhurst model all current state measurements, PURPLE *)
ToExpression["OavgciPCor" <> ToString[Evaluate[State]] <> " = OavgciPCor "];
(* Point data: A vs Ohmic(gas ex) avg ci calculated by Parkhurst
   model from OcuiCor and  giascref from state 1, MAGENTA *)
ToExpression["OcuiCorP" <> ToString[Evaluate[State]] <> " = OcuiCorP "]; (* Point
 data: A vs Ohmic (gas ex) upper  ci from giasc walking up from clow, Orange *)
ToExpression["OcuiP" <> ToString[Evaluate[State]] <> " = OcuiP "];
(*Point data: A vs  Ohmic (gas ex) upper  ci, BLUE *)
ToExpression["McckMP" <> ToString[Evaluate[State]] <> " = McckMP "];
(*Point data: A vs true mean areole avg ci, GREEN *)
ToExpression["MccAvP" <> ToString[Evaluate[State]] <> " = MccAvP "];
(*Point data: A vs FM Av inverse ci, BLACK *)
ToExpression["p" <> ToString[Evaluate[State]] <> " = p "];
(* Upper pdf distribution gs *)
ToExpression["pd" <> ToString[Evaluate[State]] <> " = pd "];
(* Lower pdf distribution gs *)
ToExpression["pu" <> ToString[Evaluate[State]] <> " = pu "];
(* Upper areole distribution gs *)
ToExpression["pl" <> ToString[Evaluate[State]] <> " = pl "];
(* Lower areole distribution gs *)
ToExpression["pT" <> ToString[Evaluate[State]] <> " = pT "];
(* Total areole distribution added in parallel gs
 for water loss CO2 gain  and not for inert gas transit *)
```

In[11618]:=

```
State = 3;
align = alignlist〚State〛;
(* set alighment to 1 for upper low matched to lower low gs,
or 0 for upper low matched to lower high gs *)
(* number of areoles *)
```

In[11620]:=

```
ToExpression["γu=" <> "Dsu" <> ToString[Evaluate[State]]]
```

Out[11620]=

$$1.32981\, e^{-22.2222\,(-0.7+x)^2} + 1.32981\, e^{-22.2222\,(-0.4+x)^2}$$

In[11621]:=

```
ToExpression["γl=" <> "Dsl" <> ToString[Evaluate[State]]]
```

Out[11621]=

$$1.32981\, e^{-22.2222\,(-0.7+x)^2} + 1.32981\, e^{-22.2222\,(-0.4+x)^2}$$

#### Find normalization condition: Laisk eq 4 such that y axis is proportion of all stomata/leaf area characterized by that conductance value given by the x axis

In[11622]:=

$$\text{norm} = \text{Re}\left[\int_0^{\infty} \gamma u \, dx\right]$$

Out[11622]=

0.998084

In[11623]:=

```
γun = γu / norm
```

Out[11623]=

$$1.00192 \left(1.32981\, e^{-22.2222\,(-0.7+x)^2} + 1.32981\, e^{-22.2222\,(-0.4+x)^2}\right)$$

In[11624]:=

$$\text{Re}\left[\int_0^{\infty} \gamma un \, dx\right]$$

Out[11624]=

1.

In[11625]:=

```
p = Plot[γun, {x, 0, xrange}, PlotRange → All, PlotStyle → {clist⟦State⟧, Thick}]
```

Out[11625]=

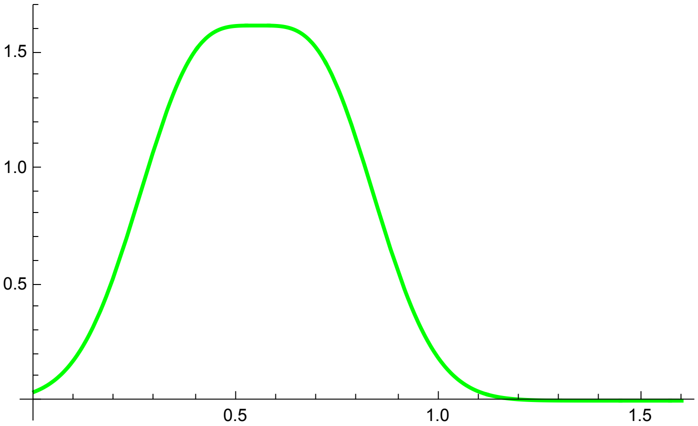


##### What is the mean values of this distribution of conductances?

In[11626]:=

$$\text{gsu} = \text{Re}\left[\int_0^\infty \gamma\text{un}\; x \, dx\right]$$

Out[11626]=

0.551145

#### Total Conductance two sides plus $\gamma$m (inert gas experiment): find apparent gias from inert gas experiment

##### Try to discretize gs; first find the bounding gs values from low to high that describe equal fractions of leaf area

In[11627]:=

```
Clear[y]
```

In[11628]:=

```
gint = Table[0, Anum];
```

In[11629]:=

```
areole = Table[0, Anum];
```

In[11630]:=

$$\text{Do}\Big[\text{sol} = \text{NSolve}\left[\int_0^y \gamma\text{un} \, dx == i / \text{Anum},\ y,\ \text{Reals}\right];$$

```
 areole⟦i⟧ = i / Anum - (i - 1) / Anum;
 y = y /. sol;
 gint⟦i⟧ = y⟦1⟧;
 Clear[y], {i, 1, Anum - 1}]
```

In[11631]:=

$$\textbf{SolL} = \textbf{NSolve}\left[\int_0^y \gamma\text{un}\, dx == .99999,\ y,\ \text{Reals}\right]$$

Out[11631]=

```
{{y → 1.31619}}
```

In[11632]:=

```
yL = y /. SolL
```

Out[11632]=

```
{1.31619}
```

In[11633]:=

```
gint〚Anum〛 = yL〚1〛
```

Out[11633]=

```
1.31619
```

#### Find the average value of gs for each of these intervals

In[11634]:=

```
gdisc = Table[0, Length[gint]];
```

In[11635]:=

$$\textbf{gdisc}[\![1]\!] = \textbf{Re}\left[\int_0^{\text{gint}[\![1]\!]} \gamma\text{un}\ x\, dx\right]$$

Out[11635]=

```
0.000642919
```

In[11636]:=

$$\textbf{Do}\left[\textbf{gdisc}[\![i]\!] = \textbf{Re}\left[\int_{\text{gint}[\![i-1]\!]}^{\text{gint}[\![i]\!]} \gamma\text{un}\ x\, dx\right],\ \{i, 2, \text{Anum}\}\right]$$

#### gdisc are the average conductances for each equal area patch of areole (1/L): sum them up to find the global average (equal weights add to 1)

In[11637]:=

$$\sum_{i=1}^{\text{Anum}} \textbf{gdisc}[\![i]\!]$$

Out[11637]=

```
0.551131
```

### Lower surface

#### Find normalization condition: Laisk eq 4 such that y axis is proportion of all stomata/leaf area characterized by that conductance value given by the x axis

In[11638]:=

$$\text{norm} = \text{Re}\left[\int_0^\infty \gamma l \, dx\right]$$

Out[11638]=

0.998084

In[11639]:=

$$\gamma ln = \gamma l / \text{norm}$$

Out[11639]=

$$1.00192 \left(1.32981\, e^{-22.2222\,(-0.7+x)^2} + 1.32981\, e^{-22.2222\,(-0.4+x)^2}\right)$$

In[11640]:=

$$\text{Re}\left[\int_0^\infty \gamma ln \, dx\right]$$

Out[11640]=

1.

In[11641]:=

```
pd = Plot[-γln, {x, 0, xrange}, PlotStyle → {clist⟦State⟧, Thick}, PlotRange → All]
```

Out[11641]=

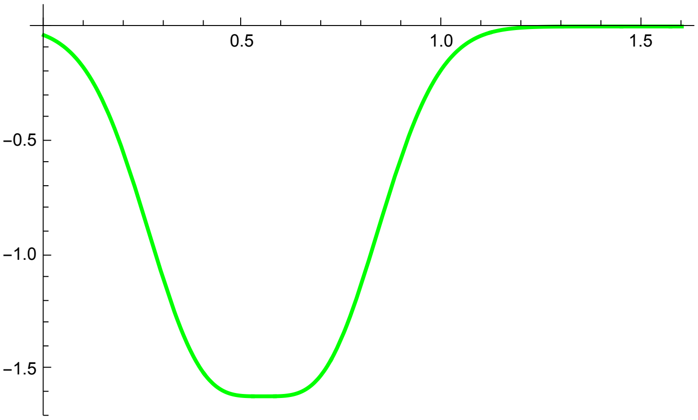


#### What is the mean values of this distribution of conductances?

In[11642]:=

$$\text{gsl} = \text{Re}\left[\int_0^\infty \gamma ln \; x \, dx\right]$$

Out[11642]=

0.551145

#### Try to discretize gs; first find the bounding gs values from low to high that describe equal fractions of leaf area

In[11643]:=

```
Clear[y]
```

In[11644]:=

```
gintl = Table[0, Anum];
```

In[11645]:=

```
areole = Table[0, Anum];
```

In[11646]:=

$$\text{Do}\Big[\text{sol} = \text{NSolve}\Big[\int_0^y \gamma\text{ln}\, dx == i / \text{Anum}, y, \text{Reals}\Big];$$

```
 areole〚i〛 = i / Anum - (i - 1) / Anum;
 y = y /. sol;
 gintl〚i〛 = y〚1〛;
 Clear[y], {i, 1, Anum - 1}]
```

In[11647]:=

$$\text{SolL} = \text{NSolve}\Big[\int_0^y \gamma\text{ln}\, dx == .99999, y, \text{Reals}\Big]$$

Out[11647]=

$$\{\{y \to 1.31619\}\}$$

In[11648]:=

```
yL = y /. SolL
```

Out[11648]=

```
{1.31619}
```

In[11649]:=

```
gintl〚Anum〛 = yL〚1〛
```

Out[11649]=

```
1.31619
```

#### Find the average value of gs for each of these intervals

In[11650]:=

```
gdiscL = Table[0, Length[gint]];
```

In[11651]:=

```
gdiscl = Table[0, Length[gint]];
```

In[11652]:=

$$\text{gdiscL}[\![1]\!] = \text{Re}\Big[\int_0^{\text{gintl}[\![1]\!]} \gamma\text{ln}\; x\, dx\Big]$$

Out[11652]=

```
0.000642919
```

In[11653]:=

$$\text{Do}\Big[\text{gdiscL}[\![i]\!] = \text{Re}\Big[\int_{\text{gintl}[\![i-1]\!]}^{\text{gintl}[\![i]\!]} \gamma\text{ln}\; x\, dx\Big], \{i, 2, \text{Anum}\}\Big]$$

gdisc are the average conductances for each equal area patch of areole (1/L): sum them up to find the global average (equal weights add to 1)

In[11654]:=

$$\sum_{i=1}^{Anum} gdiscL⟦i⟧$$

Out[11654]=

0.551131

Both gdisc gdiscL run low to high: To invert gdiscl for unaligned, or preserve order for aligned

In[11655]:=

```
If[align ≠ 1, Do[gdiscl⟦i + 1⟧ = gdiscL⟦Anum - i⟧, {i, 0, Anum - 1}], gdiscl = gdiscL];
```

Find $\gamma$ta, the total true conductance of each areole as seen by an inert gas transiting across leaf

In[11656]:=

```
γta = Table[0, Anum];
```

In[11657]:=

$$Do\left[\gamma ta⟦i⟧ = \frac{1}{\frac{1}{gdisc⟦i⟧} + \frac{Anum}{\gamma m} + \frac{1}{gdiscl⟦i⟧}}, \{i, 1, Anum\}\right]$$

Sum total conductances of each areole in parallel across leaf to find total leaf conductance as for inert gas,
and also sum the stomatal (surface) conductances of each areole for each surface, and then use these to find the conventional Ohmic definition of whole leaf gm [1/gm=1/gt-1/gsu-1/gsl], gmd (as opposed to the true value, $\gamma$m):

In[11658]:=

$$\gamma td = \sum_{i=1}^{Anum} \gamma ta⟦i⟧ ;$$

In[11659]:=

$$gsu = \sum_{i=1}^{Anum} gdisc⟦i⟧ ;$$

In[11660]:=

$$gsl = \sum_{i=1}^{Anum} gdiscl⟦i⟧ ;$$

In[11661]:=

```
gst = 1 / (1 / gsu + 1 / gsl);
```

In[11662]:=

$$\text{gmd} = \frac{1}{\frac{1}{\gamma \text{td}} - \frac{1}{\text{gsu}} - \frac{1}{\text{gsl}}};$$

##### Plot areole by areole conductances: upper, lower total (in parallel for CO2 uptake, not inert gas transport)

In[11663]:=

```
pu = ListPlot[Anum * gdisc, PlotStyle → clist〚State〛];
```

In[11664]:=

```
pl = ListPlot[Anum * gdiscl, PlotStyle → clist〚State〛];
```

In[11665]:=

```
gdiscT = Table[0, Anum];
```

In[11666]:=

```
Do[gdiscT〚i〛 = Anum (gdisc〚i〛 + gdiscl〚i〛), {i, 1, Anum}]
```

In[11667]:=

```
pT = ListPlot[gdiscT, PlotStyle → clist〚State〛];
```

##### Describe normalized dispersion of areole conductances around mean for each surface

In[11668]:=

```
sqergsu = Table[0, Anum];
sqergsl = Table[0, Anum];
```

In[11670]:=

```
Do[sqergsu〚i〛 = (Anum gdisc〚i〛 - gsu)^2, {i, 1, Anum}]
```

In[11671]:=

```
Do[sqergsl〚i〛 = (Anum gdiscl〚i〛 - gsl)^2, {i, 1, Anum}]
```

In[11672]:=

```
RMSEU = Sqrt[Total[sqergsu] / Anum];
```

In[11673]:=

```
RMSEL = Sqrt[Total[sqergsl] / Anum];
```

In[11674]:=

```
NRMSEU = RMSEU / gsu;
NRMSEL = RMSEL / gsl;
```

---

#### Calculations of areole by areole A for Wong exp with net A from lower cuvette zero

##### As vcmax is scaled to whole leaf, need to solve each areole as if it were a whole leaf: gs is re-normalized to whole leaf by Anum, and when totaling Ak to find gas exchange observed value (whole leaf) divide total by Anum.

Two ways to solve:
1. For Wong exp, simultaneously fit co2 in lower cuvette ‘cl’ and all Ak subject to constraint that sum of all lower co2 fluxes “Alow’ is zero. Ak is areole assimilation, Alow and Ahigh are the co2 fluxes across lower and upper areole surfaces.
2. For cuvette with lower cl known.

#### Declare variables

In[11676]:=

```
Ak = Table[Symbol["A" <> ToString[i]], {i, Anum}];
```

In[11677]:=

```
Avk = Table[0, Length[Anum]];
```

In[11678]:=

```
solk = Table[0, Anum];
ciUk = Table[0, Anum];
ciLk = Table[0, Anum];
AUk = Table[0, Anum];
ALk = Table[0, Anum];
At = Table[Atot, Length[Ak]];
Aktot = Table[0, Anum];
lowA = Table[0, Anum];
highA = Table[0, Anum];
avgc = Table[0, Anum];
cck = Table[0, Anum];
fc = Table[0, Anum];
sol = Table[0, Length[calist]]
```

Out[11690]=

```
{0, 0, 0, 0, 0, 0, 0, 0, 0}
```

Create a table of areole solutions to be solved for individual Aks and cl given stomatal distributions and cu.

In[11691]:=

```
Do[fc〚i〛 = c[Anum gdisc〚i〛, Anum gdiscl〚i〛, Ak〚i〛], {i, 1, Anum}]
(* At this point Ak is a list of variables A1,A2...A100 *)
```

In[11692]:=

```
fc;
```

Find expressions from avg ci for cc,k to feed into Farquhar model to find areole specific A (Ak)

In[11693]:=

$$\text{avgc} = \frac{1}{L} \int_0^L \text{fc} \, dz;$$

In[11694]:=

```
cck = avgc - Ak / gm;
```

#### Find expressions for fluxes of CO2 from each areole as functions of Ak and cl

In[11695]:=

$$\text{lowA} = -\frac{\phi\ \text{cD}}{1.6\ \tau}\ \partial_z\ \text{fc}\ /.\ \ z \to L;$$

In[11696]:=

$$\text{highA} = -\frac{\phi\ \text{cD}}{1.6\ \tau}\ \partial_z\ \text{fc}\ /.\ \ z \to 0;$$

#### Find expressions for Farquhar model A for each areole Avk from avg ci expressions as functions of Ak and cl and start equation list with constraint all lower fluxes sum to zero

In[11697]:=

```
Avk = Av /. cc → cck;
```

In[11698]:=

```
Ajk = Aj /. cc → cck;
```

In[11699]:=

```
EQlist = Table[0, Anum + 1];
```

In[11700]:=

```
EQlist〚1〛 = Total[lowA] == 0;
```

In[11701]:=

```
EQlist;
```

#### Add equalities between Farquhar model total assimilation per areole ‘Avk’ and total flux across upper and lower surfaces ‘highA-lowA’ (note sign convention: lower out is positive)

In[11702]:=

```
Do[ EQlist〚i + 1〛 = Min[Avk〚i〛, Ajk〚i〛] == highA〚i〛 - lowA〚i〛, {i, 1, Anum}]
seeds = Table[0, Anum + 1];
```

In[11704]:=

```
seeds〚1〛 = Transpose[{cl, cu}];
```

In[11705]:=

```
Aseed = Transpose[{Ak, At}];
```

In[11706]:=

```
Do[seeds〚i + 1〛 = Aseed〚i〛, {i, 1, Anum}];
```

#### Find solution to system for areole specific Ak and cl by equating all lower fluxes to zero<br>Loop through all ca values for A/ci curve, setting cu to ca and then solving system

#### and building table of solutions for each ca.

In[11707]:=

```
seeds;
```

In[11708]:=

```
Do[ca = calist〚j〛;
 EQlistcu = EQlist /. cu → calist〚j〛;
 seedscu = seeds /. cu → calist〚j〛;
 sol〚j〛 = FindRoot[EQlistcu, seedscu,  MaxIterations → 200], {j, 1, Length[calist]}]
```

#### Pull out particular solutions at ca=400 ‘calist[[8]]’ for all areole assimilation rates ‘Ak’ and and all areole ci gradients ‘fc.’

In[11709]:=

```
Aksol = Ak /. sol〚8〛 /. cu → calist〚8〛;
```

In[11710]:=

```
fcsol = fc /. sol〚8〛 /. cu → calist〚8〛;
```

#### Find upper and lower ci cl

In[11711]:=

```
ciUk = fcsol /. z → 0 /. cu → calist〚8〛;
```

In[11712]:=

```
ciLk = fcsol /. z → L /. cu → calist〚8〛;
```

In[11713]:=

```
clow = cl /. sol〚8〛 /. cu → calist〚8〛;
```

In[11714]:=

```
dcik = (ciUk - ciLk); (* dci for each areole *)
```

#### Find areole scale fluxes (pos is inward: sum for each leaf surface and add for total A) from cu=400 sol

In[11715]:=

$$\text{Do}\left[\text{AUk}[\![i]\!] = \frac{\text{gdisc}[\![i]\!]}{1.6}\ (\text{cu} - \text{ciUk}[\![i]\!]), \{i, 1, \text{Anum}\}\right]$$

In[11716]:=

$$\text{Do}\left[\text{ALk}[\![i]\!] = \frac{\text{gdiscl}[\![i]\!]}{1.6}\ (\text{clow} - \text{ciLk}[\![i]\!]), \{i, 1, \text{Anum}\}\right]$$

In[11717]:=

```
Do[Aktot〚i〛 = AUk〚i〛 + ALk〚i〛 /. cu → calist〚8〛, {i, 1, Anum}]
```

#### Check solution conserves CO2

##### Find average ci and cc in each individual areole

In[11718]:=

```
cikM = avgc /. sol〚8〛 /. cu → calist〚8〛;
cckM = cikM - Aksol / gm;
```

In[11720]:=

```
AvjkMcc = Table[0, Length[cckM]]
```

Out[11720]=

```
{0, 0, 0, 0, 0, 0, 0, 0, 0, 0, 0, 0, 0, 0, 0, 0, 0, 0, 0, 0, 0, 0, 0, 0,
 0, 0, 0, 0, 0, 0, 0, 0, 0, 0, 0, 0, 0, 0, 0, 0, 0, 0, 0, 0, 0, 0, 0, 0, 0,
 0, 0, 0, 0, 0, 0, 0, 0, 0, 0, 0, 0, 0, 0, 0, 0, 0, 0, 0, 0, 0, 0, 0, 0, 0,
 0, 0, 0, 0, 0, 0, 0, 0, 0, 0, 0, 0, 0, 0, 0, 0, 0, 0, 0, 0, 0, 0, 0, 0, 0, 0}
```

##### Find A for each areole based on avg cc and Av Farquhar model (should match Ak as used avg cc to drive areole model)

In[11721]:=

```
Do[AvjkMcc〚i〛 = 10^6 Min[Av, Aj] /. cc → cckM [[i]], {i, 1, Length[cckM]}]
(* areole scale Farquhar model *)
```

##### Find totals at leaf level for different representations of total A

In[11722]:=

```
10^6 Total[Aksol] / Anum (* Areole  solutions for Ak *)
```

Out[11722]=

```
22.0887
```

In[11723]:=

```
10^6 Total[Aktot] (* Sum upper and lower CO2 fluxes for each areole *)
```

Out[11723]=

```
22.0887
```

In[11724]:=

```
Total[AvjkMcc] / Anum
 (* Areole scale Farquahr model mean, should be exactly Aktot *)
```

Out[11724]=

```
22.0887
```

In[11725]:=

```
10^6 Av /. cc → Total[cckM] / Anum
   (* Farquhar model inverted at leaf scale based on average areole mean ci *)
```

Out[11725]=

```
25.7501
```

##### Check upper and lower individual areole fluxes of CO2: ‘LFA’ is total absolute

##### fluxes from lower surface as index of how out of EQ ind areoles are.

In[11726]:=

```
AUksol = Table[0, Anum];
ALksol = Table[0, Anum];
Do[AUksol〚i〛 = gdisc〚i〛/1.6 (cu - ciUk〚i〛) /. cu → calist〚8〛, {i, 1, Anum}];
Do[ALksol〚i〛 = gdiscl〚i〛/1.6 (clow - ciLk〚i〛), {i, 1, Anum}];
AUksol 10^6 Anum;
ALksol 10^6 Anum;
(AUksol + ALksol) 10^6 Anum;
Total[ALksol] (* Expected value zero *)
LFA = Total[Abs[ALksol]] 10^6
```

Out[11733]=

$9.1056 \times 10^{-21}$

Out[11734]=

2.89773

In[11735]:=

```
LFAErr = 100 LFA / (Total[(AUksol + ALksol)] 10^6 )
```

Out[11735]=

13.1187

### Find Ohmic Equivalent terms as observed by gas exchange

In[11736]:=

```
AkGT = Total[Aktot];
(* Gas ex measures total CO2 flux into leaf: for some experiments lower
   is net zero aso thia represents total CO2 into upper surface *)
```

##### Ohmic model ci,u based on observed upper surface gx (AkGT, gsu)

In[11737]:=

```
Ocui = cu - 1.6 AkGT / gsu /. cu → calist〚8〛
```

Out[11737]=

0.000335874

##### Ohmic ci,l based on zero lower net flux

In[11738]:=

```
Ocli = clow ;(* Ohmic lower ci*)
```

##### Delta ci from Ohmic models

In[11739]:=

```
Odci = Ocui - Ocli; (*Ohmic delta ci through leaf*)
```

#### Find Ohmic gias in water units from Parkhurst model of ci with uptake from one surface

In[11740]:=

```
ORiasc = 2 Odci / AkGT (* Ohmic IAS Res to co2 based on Parkhurst idea that for
    homogeneous uptake through thickness avg co2 mol travels half distance *)
```

Out[11740]=

```
0.721916
```

In[11741]:=

```
Ogiasc = 1 / ORiasc (* compare to giasc *)
```

Out[11741]=

```
1.3852
```

In[11742]:=

```
ORias = ORiasc / 1.6 (* Ohmic IAS Res to H2O*)
```

Out[11742]=

```
0.451197
```

In[11743]:=

```
Ogias = 1 / ORias (* Ohmic gias for water, compare to gias *)
```

Out[11743]=

```
2.21633
```

In[11744]:=

```
Oavgci = Ocui - AkGT / (3 Ogiasc)
```

Out[11744]=

```
0.000330559
```

#### Ohmic average ci and cui computed using ‘true’ reference giasc

#### State 1 only: Set giascref value to current giasc

In[11745]:=

```
OgiascRef = If[State == 1, Ogiasc, OgiascRef] (* Set ref value for remaining sims *)
```

Out[11745]=

```
1.48689
```

In[11746]:=

```
OcuiCor = clow + AkGT / (2 OgiascRef)
   (* Ohmic upper ci 'corrected' for unsat with reference state Ogiasc *)
```

Out[11746]=

```
0.000335329
```

In[11747]:=

```
OavgciRef = Ocui - AkGT / (3 OgiascRef)
   (* Ohmic avg ci using a giascref measured in first state and assumed
     constant - but if mde this correction would also correct cui, as below *)
```

Out[11747]=

```
0.000330922
```

In[11748]:=

```
OavgciCor = OcuiCor - AkGT / (3 OgiascRef)
    (* Ohmic avg ci 'corrected' for unsat with reference state giasc *)
```

Out[11748]=

```
0.000330377
```

#### Areole (true) ci measures and aggregates (mean across areoles ))

In[11749]:=

```
ciukM = Total[ciUk] / Anum;
```

In[11750]:=

```
cilkM = Total[ciLk] / Anum;
```

In[11751]:=

```
McckM = Total[cckM] / Anum ;(* mean of cc's across areoles *)
```

In[11752]:=

```
McikM = Total[cikM] / Anum; (* mean of average ci's across areoles *)
```

In[11753]:=

```
dcikM = Total[dcik] / Anum; (* average dci across all areoles *)
```

In[11754]:=

```
Mgmk = AkGT / (McikM - McckM)
```

Out[11754]=

```
0.2
```

In[11755]:=

```
Mgiasck = AkGT / (3 (ciukM - McikM))
```

Out[11755]=

```
1.57031
```

In[11756]:=

```
MgmkErr = (gm - Mgmk) / gm;
MgiasckErr = (giasc - Mgiasck) / giasc;
```

##### Inverse modeling of Ohmic avg ci, ciu, cc from true FM fed A averaged across leaf surface and true gm, giasc compared to areole mean quantities: Expected to hold for all sims (Check) as products of areole specific properties with constants (gm, giasc) should be well-behaved.

In[11758]:=

```
MccAvj = cc /. FindRoot[AkGT == Min[Av, Aj], {cc, McckM}]
```

Out[11758]=

```
0.000211993
```

In[11759]:=

```
MciAvj = MccAvj + AkGT / gm
```

Out[11759]=

```
0.000322436
```

In[11760]:=

```
MciAVJErr = 100 (McikM - MciAvj) / McikM
```

Out[11760]=

```
0.412046
```

In[11761]:=

```
MciuAvj = MciAvj + AkGT / (3 giasc)
```

Out[11761]=

```
0.000327125
```

In[11762]:=

```
MciuAvjErr = 100 (ciukM - MciuAvj) / ciukM
```

Out[11762]=

```
0.406164
```

#### Ohmic gm inference based on current observed gias,c AkGT and inverted FM to get Ohmic cc (MccAv)

In[11763]:=

```
Ogm = AkGT / (Oavgci - MccAvj) (* Allows giasc to change in reponse to info about
   dci from zero net lower flux and so absorb error: expect compensates *)
```

Out[11763]=

```
0.186299
```

#### Ohmic gm from Ocui and gias,c corrected back to ref state

In[11764]:=

```
OgmRef = AkGT / (OavgciRef - MccAvj) (* using ref state from
   first run should lead to large errors as distribution changes *)
```

Out[11764]=

```
0.185729
```

#### Ohmic gm from cui walked up from cL and gias,c corrected back to ref state

In[11765]:=

```
OgmCor = AkGT / (OavgciCor - MccAvj)
```

Out[11765]=

```
0.186585
```

#### Ohmic errors relative to true areole means: This comparison is valid if areole means behave well above

In[11766]:=

```
ciAvgRefErr = 100 (MciAvj - OavgciRef) / MciAvj
   (* Percent error of average ci walked down from Ociu and ref giasc *)
```

Out[11766]=

```
-2.63182
```

In[11767]:=

```
ciAvgCorErr = 100 (MciAvj - OavgciCor) / MciAvj
   (* Percent error of average ci walked down from OciuCor and ref giasc *)
```

Out[11767]=

```
-2.4627
```

In[11768]:=

```
ciUErr = 100 (ciukM - Ocui) / ciukM
   (* Percent error of upper ci calculated gas ex vs true areole mean value *)
```

Out[11768]=

```
-2.25748
```

In[11769]:=

```
ciLErr = 100 (cilkM - Ocli) / cilkM
```

Out[11769]=

```
-2.01447
```

In[11770]:=

```
ciUCorErr =
 100 (ciukM - OcuiCor) / ciukM (* Error in ciu walked up from clow with giascref *)
```

Out[11770]=

```
-2.09147
```

In[11771]:=

```
gsuErr = 100 (gsu - (1.6  AkGT / (cu - MciuAvj))) / gsu /.
  cu → calist⟦8⟧ (* Percent error in gsu relative to value that gives correct
    Fm expected value in OHmic calculation: gsu is true average for surface,
   but as it is variable at areole level and A is too so the ratio of the
    averages misbehaves. Suppressing as not sure makes sense to show? *)
```

Out[11771]=

```
12.0055
```

In[11772]:=

```
gsuCorErr =
 100 (gsu - (1.6 AkGT / (cu - OcuiCor))) / gsu /. cu → calist⟦8⟧ (*error in inferenece
    of gsu based on correcting from lower surface with ref giasc *)
```

Out[11772]=

```
0.843162
```

In[11773]:=

```
NOdci = Odci / dcikM (* cui-clow relative to true mean areole dci *)
```

Out[11773]=

```
1.13363
```

In[11774]:=

```
OgmErr = 100 (gm - Ogm) / gm
```

Out[11774]=

```
6.85056
```

In[11775]:=

```
OgmRefErr = 100 (gm - OgmRef) / gm
```

Out[11775]=

```
7.13528
```

In[11776]:=

```
OgmCorErr = 100 (gm - OgmCor) / gm
```

Out[11776]=

```
6.70754
```

In[11777]:=

```
OgiascErr = 100 (giasc - Ogiasc) / giasc;
```

#### Plot A/ci results

In[11778]:=

```
fmcc = 10^-6 Table[10 i, {i, 1, 40}];
```

In[11779]:=

```
fmA = Table[0, Length[fmcc]];
```

In[11780]:=

```
Length[fmA]
```

Out[11780]=

```
40
```

In[11781]:=

```
Length
```

Out[11781]=

```
Length
```

In[11782]:=

```
Do[fmA〚i〛 = Min[Av, Aj] /. cc → fmcc〚i〛, {i, 1, Length[fmcc]}]
```

In[11783]:=

```
N[fmA]
```

Out[11783]=

{-0.0000125, $-7.5 \times 10^{-6}$, $-3.40909 \times 10^{-6}$, 0., $1.96162 \times 10^{-6}$, $3.84776 \times 10^{-6}$,
$5.66269 \times 10^{-6}$, $7.41038 \times 10^{-6}$, $9.09449 \times 10^{-6}$, 0.0000107184, 0.0000122854,
0.0000137983, 0.0000152598, 0.0000166727, 0.0000179348, 0.00001875, 0.0000195,
0.0000201923, 0.0000208333, 0.0000214286, 0.0000219828, 0.0000225, 0.0000229839,
0.0000234375, 0.0000238636, 0.0000242647, 0.0000246429, 0.000025, 0.0000253378,
0.0000256579, 0.0000259615, 0.00002625, 0.0000265244, 0.0000267857,
0.0000270349, 0.0000272727, 0.0000275, 0.0000277174, 0.0000279255, 0.000028125}

In[11784]:=

```
fmAcc = Transpose[{fmcc, fmA}];
fmAccP = ListPlot[fmAcc, PlotStyle → Black, Joined → True]
 (* True Farquhar model A/ci relation at areole scale *)
```

Out[11785]=

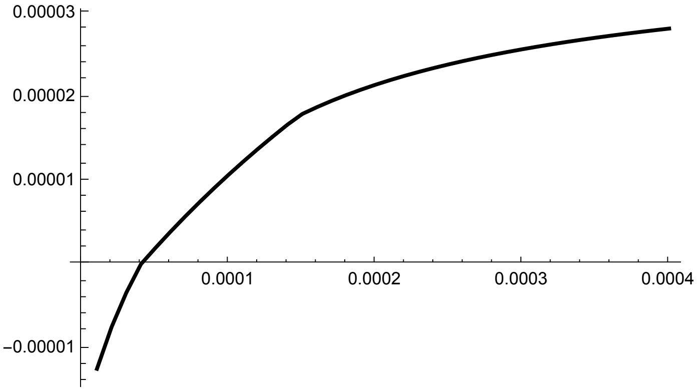


In[11786]:=

```
OciavgP = ListPlot[{{Oavgci, AkGT}}, PlotStyle → Purple]; (* find avg ci
 from PM and walking down from ciu using giasc from current state *)
```

In[11787]:=

```
OciavgPref = ListPlot[{{OavgciRef, AkGT}}, PlotStyle → Red];
(* find avg ci from PM and walking down from ciu using
 a giascref from ref state and assuming does not change. *)
```

In[11788]:=

```
OavgciPCor = ListPlot[{{OavgciCor, AkGT}}, PlotStyle → Magenta];
```

In[11789]:=

```
OcuiCorP = ListPlot[{{OcuiCor, AkGT}}, PlotStyle → Orange];
(* find ciu from PM and walking up from cil using giasc,ref from ref state. *)
```

In[11790]:=

```
OcuiP = ListPlot[{{Ocui, AkGT}}, PlotStyle → Blue]; (* gas x cui *)
```

In[11791]:=

```
McckMP = ListPlot[{{McckM, AkGT}}, PlotStyle → Green];
(* Measured A vs actual mean areole average ci*)
```

In[11792]:=

```
MccAvP = ListPlot[{{MccAv, AkGT}}, PlotStyle → Black];
(* Measured A vs FM Av inverse ci*)
```

In[11793]:=

```
Show[MccAvP, McckMP]
```

Out[11793]=

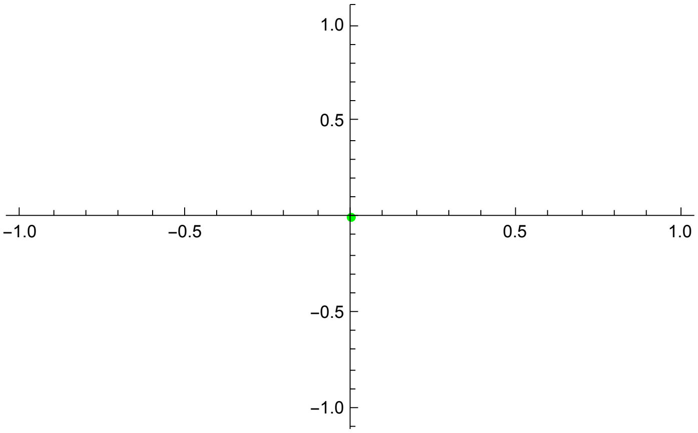


In[11794]:=

```
Show[fmAccP, OciavgP, OciavgPref, OcuiCorP, OcuiP, OavgciPCor, MccAvP]
```

Out[11794]=

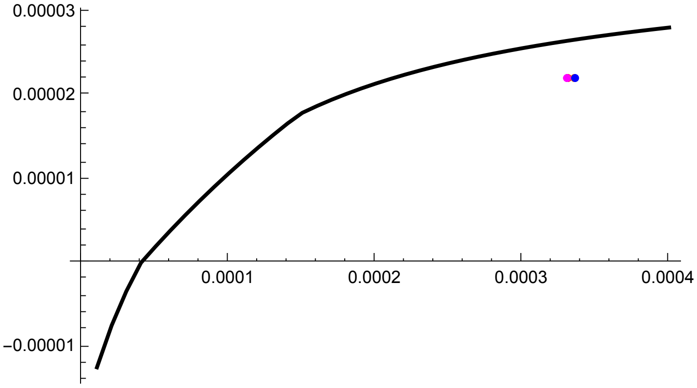


#### Scaled A/ci curves at areole scale: ‘acik’ is areole avg ci and A from solution so should follow FM; aciUk is ciU vs sum of upper and lower fluxes (should be equal to Aksol) but will show deviation from FM to extent lower fluxes non-zero.

In[11795]:=

```
Acik = Transpose[{10^6 cikM, 10^6 Aksol}];
AciUk = Transpose[{10^6 ciUk, 10^6 Anum Aktot}];
AUciUk = Transpose[{10^6 ciUk, 10^6 Anum AUksol}];
```

In[11798]:=

```
AcikP = ListPlot[Acik, PlotStyle → {Red, Thick}];
```

In[11799]:=

```
AciUkP = ListPlot[AciUk, PlotStyle → {Blue, Thick}];
```

In[11800]:=

```
AUciUkP = ListPlot[AUciUk, PlotStyle → {Magenta, Thick}];
```

In[11801]:=

```
scfmAci = Transpose[{10^6 fmcc, 10^6 fmA}];
scfmAciP = ListPlot[scfmAci, PlotStyle → {Black, Thick}, Joined → True];
(* True Farquhar model A/ci relation at areole scale *)
```

In[11803]:=

```
scOciavgPref = ListPlot[{{10^6 OavgciRef, 10^6 AkGT}},
   PlotStyle → Red, PlotMarkers → "OpenMarkers"]; (* find avg ci
 from PM and walking down from ciu using a giasc from ref state  *)
```

In[11804]:=

```
scOcuiP = ListPlot[{{10^6 Ocui, 10^6 AkGT}},
   PlotStyle → Blue, PlotMarkers → "OpenMarkers"]; (* gas x cui *)
```

In[11805]:=

```
Show[scfmAciP, AUciUkP, AciUkP, AcikP, scOcuiP,
 scOciavgPref, PlotRange → All, AxesOrigin → {0, 0},
 AxesStyle → Directive[Black, 28], ImageSize → 600, AspectRatio → 1]
```

Out[11805]=

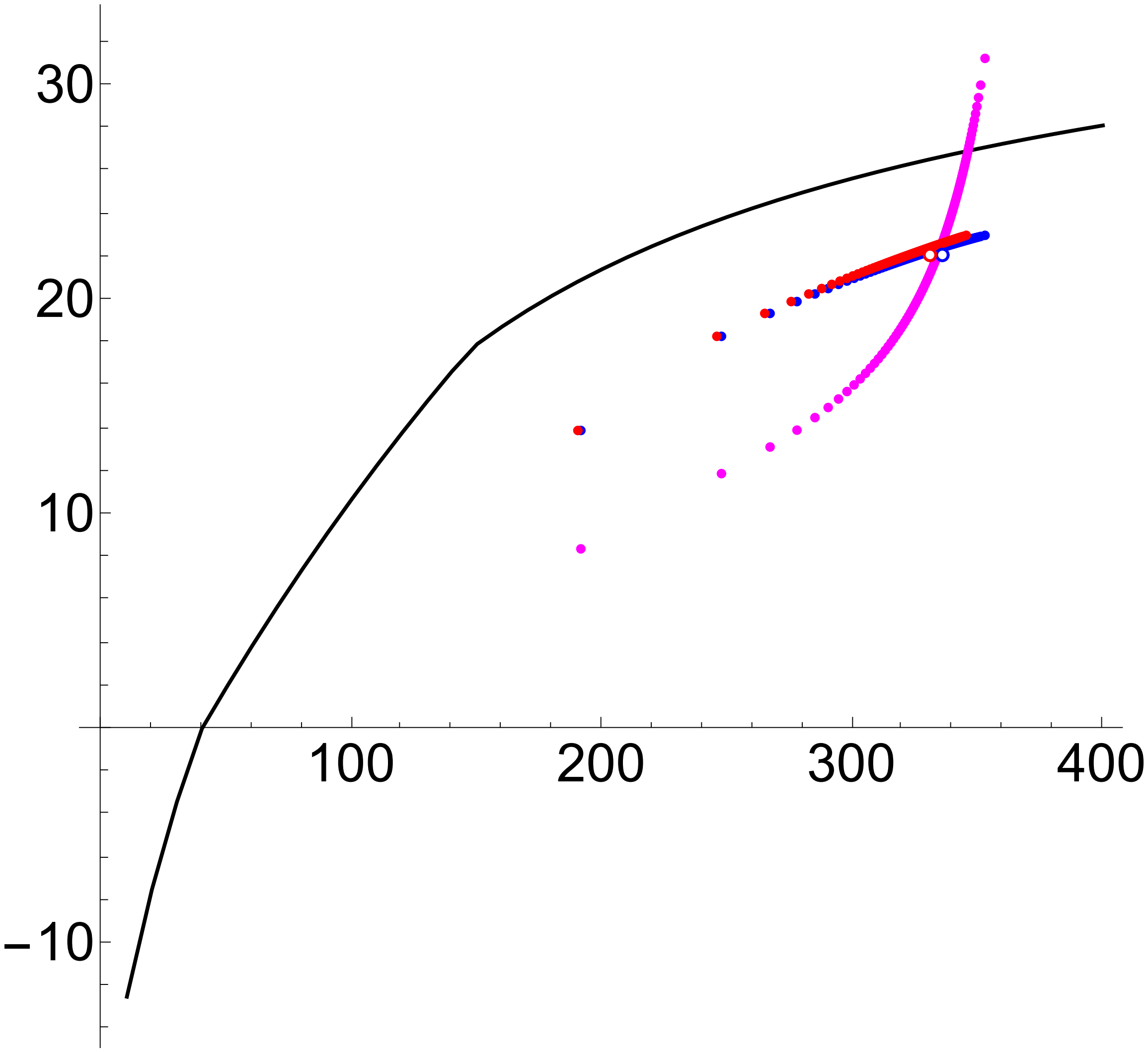

#### Build A Oci_avg curve from all solutions

In[11806]:=

```
sol〚1〛;
```

In[11807]:=

```
AllOcui = Table[0, Length[calist]];
AllOavgci = Table[0, Length[calist]];
AllAkGT = Table[0, Length[calist]];
```

In[11810]:=

```
Do[ca = calist〚j〛;
 Aksol = Ak /. sol〚j〛 /. cu → calist〚j〛;
 fcsol = fc /. sol〚j〛 /. cu → calist〚j〛;
 ciUk = fcsol /. z → 0 /. cu → calist〚j〛;
 ciLk = fcsol /. z → L /. cu → calist〚j〛;
 clow = cl /. sol〚j〛 /. cu → calist〚j〛;
 AkGT = Total[Aksol] / Anum;
 Ocui = cu - 1.6 AkGT / gsu (* Ohmic upper ci*) /. cu → calist〚j〛;
 Oavgci = Ocui - AkGT / (3 Ogiasc);
 AllOcui〚j〛 = Ocui;
 AllOavgci〚j〛 = Oavgci;
 AllAkGT〚j〛 = AkGT;
 OAciu = Transpose[{AllOcui, AllAkGT}];
 OAciavg = Transpose[{AllOavgci, AllAkGT}], {j, 1, Length[calist]}]
```

In[11811]:=

```
OAciavgP = ListPlot[OAciavg, PlotStyle → Red, Joined → True];
(* State 1 ref curve avg ci PM model and gasx cui *)
OAciuP = ListPlot[OAciu, PlotStyle → Blue, Joined → True];
(* State 1 ref curve gasx cui *)
```

#### Black line is Farquhar model and areole scale true relation, Red is gas ex A/ci based on Ohmic ci_avg using Ogiasc, Blue is Ohmic A/ciu.

In[11813]:=

```
Show[OAciuP, fmAccP, OAciavgP, PlotRange → All]
```

Out[11813]=

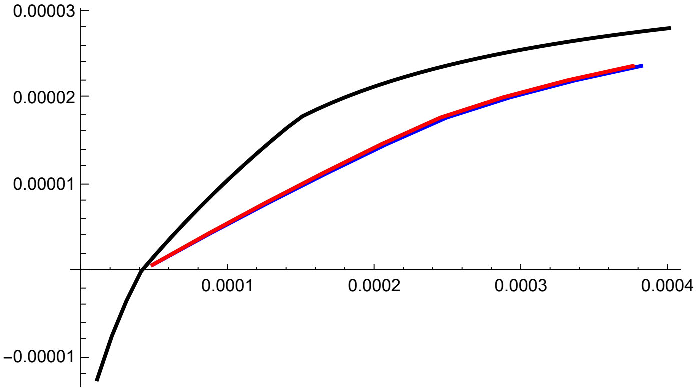


In[11814]:=

```
Egs = gsu;
```

#### Accumulate Plots: avgciAciP and ciAciP are state 1 ref curves

In[11815]:=

```
ToExpression["OAciavgP" <> ToString[Evaluate[State]] <> " = OAciavgP "];
(* Aci curve from state of choice RED *)
ToExpression["OAciuP" <> ToString[Evaluate[State]] <> " = OAciuP "];
(* Aciu curve from state of choice BLUE *)
ToExpression["fmAccP" <> ToString[Evaluate[State]] <> " = fmAccP "];
(* Aci curve Farquhar model for kth areole ci, BLACK *)
ToExpression["OciavgPref" <> ToString[Evaluate[State]] <> " = OciavgPref "];
(* Point data: A vs Ohmic(gas ex) avg ci calculated by Parkhurst
   model from Ocui and assuming giascref from state 1, RED *)
ToExpression["OciavgP" <> ToString[Evaluate[State]] <> " = OciavgP "];
(*Point data: A vs  Ohmic (gas ex) avg ci calculated
   by Parkhurst model all current state measurements, PURPLE *)
ToExpression["OavgciPCor" <> ToString[Evaluate[State]] <> " = OavgciPCor "];
(* Point data: A vs Ohmic(gas ex) avg ci calculated by Parkhurst
   model from OcuiCor and  giascref from state 1, MAGENTA *)
ToExpression["OcuiCorP" <> ToString[Evaluate[State]] <> " = OcuiCorP "]; (* Point
 data: A vs Ohmic (gas ex) upper  ci from giasc walking up from clow, Orange *)
ToExpression["OcuiP" <> ToString[Evaluate[State]] <> " = OcuiP "];
(*Point data: A vs  Ohmic (gas ex) upper  ci, BLUE *)
ToExpression["McckMP" <> ToString[Evaluate[State]] <> " = McckMP "];
(*Point data: A vs true mean areole avg ci, GREEN *)
ToExpression["MccAvP" <> ToString[Evaluate[State]] <> " = MccAvP "];
(*Point data: A vs FM Av inverse ci, BLACK *)
ToExpression["p" <> ToString[Evaluate[State]] <> " = p "];
(* Upper pdf distribution gs *)
ToExpression["pd" <> ToString[Evaluate[State]] <> " = pd "];
(* Lower pdf distribution gs *)
ToExpression["pu" <> ToString[Evaluate[State]] <> " = pu "];
(* Upper areole distribution gs *)
ToExpression["pl" <> ToString[Evaluate[State]] <> " = pl "];
(* Lower areole distribution gs *)
ToExpression["pT" <> ToString[Evaluate[State]] <> " = pT "];
(* Total areole distribution added in parallel gs
 for water loss CO2 gain  and not for inert gas transit *)
```

In[11858]:=

```
State = 4;
align = alignlist〚State〛;
(* set alighment to 1 for upper low matched to lower low gs,
or 0 for upper low matched to lower high gs *)
(* number of areoles *)
```

In[11860]:=

```
ToExpression["γu=" <> "Dsu" <> ToString[Evaluate[State]]]
```

Out[11860]=

$$1.32981\, e^{-22.2222\,(-0.75+x)^2} + 1.99471\, e^{-50.\,(-0.3+x)^2}$$

In[11861]:=

```
ToExpression["γl=" <> "Dsl" <> ToString[Evaluate[State]]]
```

Out[11861]=

$$1.32981\, e^{-22.2222\,(-0.75+x)^2} + 1.99471\, e^{-50.\,(-0.3+x)^2}$$

#### Find normalization condition: Laisk eq 4 such that y axis is proportion of all stomata/leaf area characterized by that conductance value given by the x axis

In[11862]:=

$$\text{norm} = \text{Re}\left[\int_0^\infty \gamma u \, dx\right]$$

Out[11862]=

0.999325

In[11863]:=

```
γun = γu / norm
```

Out[11863]=

$$1.00068 \left(1.32981\, e^{-22.2222\,(-0.75+x)^2} + 1.99471\, e^{-50.\,(-0.3+x)^2}\right)$$

In[11864]:=

$$\text{Re}\left[\int_0^\infty \gamma un \, dx\right]$$

Out[11864]=

1.

In[11865]:=

```
p = Plot[γun, {x, 0, xrange}, PlotRange → All, PlotStyle → {clist⟦State⟧, Thick}]
```

Out[11865]=

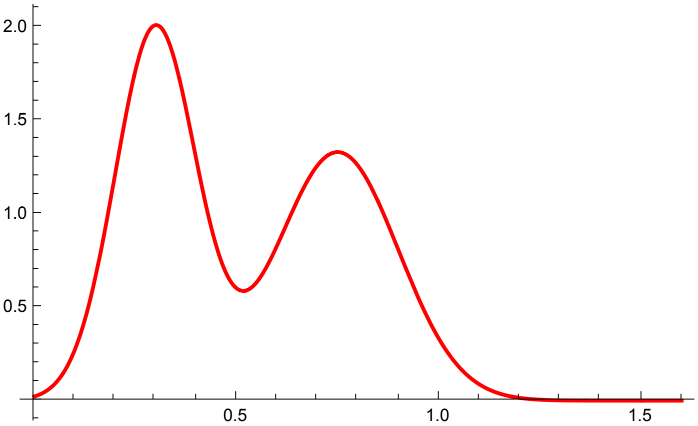


##### What is the mean values of this distribution of conductances?

In[11866]:=

$$\text{gsu} = \text{Re}\left[\int_0^\infty \gamma\text{un}\ x\, dx\right]$$

Out[11866]=

0.525374

#### Total Conductance two sides plus $\gamma$m (inert gas experiment): find apparent gias from inert gas experiment

##### Try to discretize gs; first find the bounding gs values from low to high that describe equal fractions of leaf area

In[11867]:=

```
Clear[y]
```

In[11868]:=

```
gint = Table[0, Anum];
```

In[11869]:=

```
areole = Table[0, Anum];
```

In[11870]:=

$$\text{Do}\Big[\text{sol} = \text{NSolve}\left[\int_0^y \gamma\text{un}\, dx == i / \text{Anum},\ y,\ \text{Reals}\right];$$

```
 areole⟦i⟧ = i / Anum - (i - 1) / Anum;
 y = y /. sol;
 gint⟦i⟧ = y⟦1⟧;
 Clear[y], {i, 1, Anum - 1}]
```

In[11871]:=

$$\textbf{SolL} = \textbf{NSolve}\left[\int_0^y \gamma un \, dx == .99999,\ y,\ \text{Reals}\right]$$

Out[11871]=

```
{{y → 1.36615}}
```

In[11872]:=

```
yL = y /. SolL
```

Out[11872]=

```
{1.36615}
```

In[11873]:=

```
gint〚Anum〛 = yL〚1〛
```

Out[11873]=

```
1.36615
```

#### Find the average value of gs for each of these intervals

In[11874]:=

```
gdisc = Table[0, Length[gint]];
```

In[11875]:=

$$\text{gdisc}[\![1]\!] = \text{Re}\left[\int_0^{\text{gint}[\![1]\!]} \gamma un \, x \, dx\right]$$

Out[11875]=

```
0.000662693
```

In[11876]:=

$$\text{Do}\left[\text{gdisc}[\![i]\!] = \text{Re}\left[\int_{\text{gint}[\![i-1]\!]}^{\text{gint}[\![i]\!]} \gamma un \, x \, dx\right],\ \{i, 2, \text{Anum}\}\right]$$

#### gdisc are the average conductances for each equal area patch of areole (1/L): sum them up to find the global average (equal weights add to 1)

In[11877]:=

$$\sum_{i=1}^{\text{Anum}} \text{gdisc}[\![i]\!]$$

Out[11877]=

```
0.52536
```

### Lower surface

#### Find normalization condition: Laisk eq 4 such that y axis is proportion of all stomata/leaf area characterized by that conductance value given by the x axis

In[11878]:=

$$\mathbf{norm} = \mathbf{Re}\left[\int_0^\infty \gamma l \, dx\right]$$

Out[11878]=

0.999325

In[11879]:=

$$\gamma ln = \gamma l / \mathbf{norm}$$

Out[11879]=

$$1.00068 \left(1.32981 \, e^{-22.2222 \, (-0.75+x)^2} + 1.99471 \, e^{-50. \, (-0.3+x)^2}\right)$$

In[11880]:=

$$\mathbf{Re}\left[\int_0^\infty \gamma ln \, dx\right]$$

Out[11880]=

1.

In[11881]:=

```
pd = Plot[-γln, {x, 0, xrange}, PlotStyle → {clist〚State〛, Thick}, PlotRange → All]
```

Out[11881]=

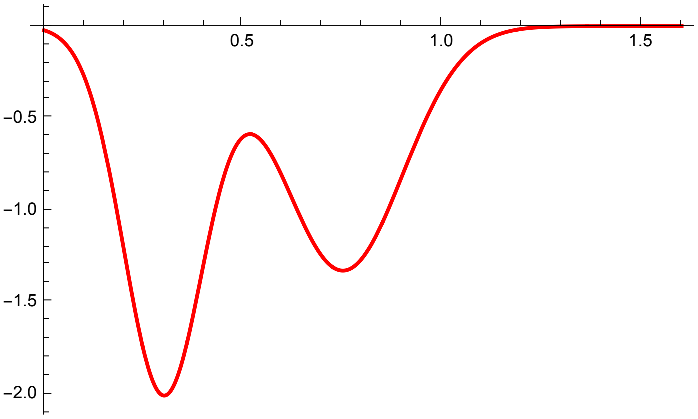


#### What is the mean values of this distribution of conductances?

In[11882]:=

$$\mathbf{gsl} = \mathbf{Re}\left[\int_0^\infty \gamma ln \, x \, dx\right]$$

Out[11882]=

0.525374

#### Try to discretize gs; first find the bounding gs values from low to high that describe equal fractions of leaf area

In[11883]:=

```
Clear[y]
```

In[11884]:=

```
gintl = Table[0, Anum];
```

In[11885]:=

```
areole = Table[0, Anum];
```

In[11886]:=

$$\text{Do}\Big[\text{sol} = \text{NSolve}\Big[\int_0^y \gamma\text{ln}\, dx == i/\text{Anum}, y, \text{Reals}\Big];$$

```
 areole〚i〛 = i / Anum - (i - 1) / Anum;
 y = y /. sol;
 gintl〚i〛 = y〚1〛;
 Clear[y], {i, 1, Anum - 1}]
```

In[11887]:=

$$\text{SolL} = \text{NSolve}\Big[\int_0^y \gamma\text{ln}\, dx == .99999, y, \text{Reals}\Big]$$

Out[11887]=

```
{{y → 1.36615}}
```

In[11888]:=

```
yL = y /. SolL
```

Out[11888]=

```
{1.36615}
```

In[11889]:=

```
gintl〚Anum〛 = yL〚1〛
```

Out[11889]=

```
1.36615
```

#### Find the average value of gs for each of these intervals

In[11890]:=

```
gdiscL = Table[0, Length[gint]];
```

In[11891]:=

```
gdiscl = Table[0, Length[gint]];
```

In[11892]:=

$$\text{gdiscL}[\![1]\!] = \text{Re}\Big[\int_0^{\text{gintl}[\![1]\!]} \gamma\text{ln}\, x\, dx\Big]$$

Out[11892]=

```
0.000662693
```

In[11893]:=

$$\text{Do}\Big[\text{gdiscL}[\![i]\!] = \text{Re}\Big[\int_{\text{gintl}[\![i-1]\!]}^{\text{gintl}[\![i]\!]} \gamma\text{ln}\, x\, dx\Big], \{i, 2, \text{Anum}\}\Big]$$

gdisc are the average conductances for each equal area patch of areole (1/L): sum them up to find the global average (equal weights add to 1)

In[11894]:=

$$\sum_{i=1}^{Anum} gdiscL[\![i]\!]$$

Out[11894]=

0.52536

Both gdisc gdiscL run low to high: To invert gdiscl for unaligned, or preserve order for aligned

In[11895]:=

```
If[align ≠ 1, Do[gdiscl〚i + 1〛 = gdiscL〚Anum - i〛, {i, 0, Anum - 1}], gdiscl = gdiscL];
```

Find $\gamma$ta, the total true conductance of each areole as seen by an inert gas transiting across leaf

In[11896]:=

```
γta = Table[0, Anum];
```

In[11897]:=

$$Do\left[\gamma ta[\![i]\!] = \frac{1}{\frac{1}{gdisc[\![i]\!]} + \frac{Anum}{\gamma m} + \frac{1}{gdiscl[\![i]\!]}}, \{i, 1, Anum\}\right]$$

Sum total conductances of each areole in parallel across leaf to find total leaf conductance as for inert gas,
and also sum the stomatal (surface) conductances of each areole for each surface, and then use these to find the conventional Ohmic definition of whole leaf gm [1/gm=1/gt-1/gsu-1/gsl], gmd (as opposed to the true value, $\gamma$m):

In[11898]:=

$$\gamma td = \sum_{i=1}^{Anum} \gamma ta[\![i]\!];$$

In[11899]:=

$$gsu = \sum_{i=1}^{Anum} gdisc[\![i]\!];$$

In[11900]:=

$$gsl = \sum_{i=1}^{Anum} gdiscl[\![i]\!];$$

In[11901]:=

```
gst = 1 / (1 / gsu + 1 / gsl);
```

In[11902]:=

$$\text{gmd} = \frac{1}{\frac{1}{\gamma\text{td}} - \frac{1}{\text{gsu}} - \frac{1}{\text{gsl}}};$$

##### Plot areole by areole conductances: upper, lower total (in parallel for CO2 uptake, not inert gas transport)

In[11903]:=

```
pu = ListPlot[Anum * gdisc, PlotStyle → clist〚State〛];
```

In[11904]:=

```
pl = ListPlot[Anum * gdiscl, PlotStyle → clist〚State〛];
```

In[11905]:=

```
gdiscT = Table[0, Anum];
```

In[11906]:=

```
Do[gdiscT〚i〛 = Anum (gdisc〚i〛 + gdiscl〚i〛), {i, 1, Anum}]
```

In[11907]:=

```
pT = ListPlot[gdiscT, PlotStyle → clist〚State〛];
```

##### Describe normalized dispersion of areole conductances around mean for each surface

In[11908]:=

```
sqergsu = Table[0, Anum];
sqergsl = Table[0, Anum];
```

In[11910]:=

```
Do[sqergsu〚i〛 = (Anum gdisc〚i〛 - gsu)^2, {i, 1, Anum}]
```

In[11911]:=

```
Do[sqergsl〚i〛 = (Anum gdiscl〚i〛 - gsl)^2, {i, 1, Anum}]
```

In[11912]:=

```
RMSEU = Sqrt[Total[sqergsu] / Anum];
```

In[11913]:=

```
RMSEL = Sqrt[Total[sqergsl] / Anum];
```

In[11914]:=

```
NRMSEU = RMSEU / gsu;
NRMSEL = RMSEL / gsl;
```

---

#### Calculations of areole by areole A for Wong exp with net A from lower cuvette zero

As vcmax is scaled to whole leaf, need to solve each areole as if it were a whole leaf: gs is re-normalized to whole leaf by Anum, and when totaling Ak to find gas exchange observed value (whole leaf) divide total by Anum.

Two ways to solve:
1. For Wong exp, simultaneously fit co2 in lower cuvette ‘cl’ and all Ak subject to constraint that sum of all lower co2 fluxes “Alow’ is zero. Ak is areole assimilation, Alow and Ahigh are the co2 fluxes across lower and upper areole surfaces.
2. For cuvette with lower cl known.

Declare variables

In[11916]:=

```
Ak = Table[Symbol["A" <> ToString[i]], {i, Anum}];
```

In[11917]:=

```
Avk = Table[0, Length[Anum]];
```

In[11918]:=

```
solk = Table[0, Anum];
ciUk = Table[0, Anum];
ciLk = Table[0, Anum];
AUk = Table[0, Anum];
ALk = Table[0, Anum];
At = Table[Atot, Length[Ak]];
Aktot = Table[0, Anum];
lowA = Table[0, Anum];
highA = Table[0, Anum];
avgc = Table[0, Anum];
cck = Table[0, Anum];
fc = Table[0, Anum];
sol = Table[0, Length[calist]]
```

Out[11930]=

```
{0, 0, 0, 0, 0, 0, 0, 0, 0}
```

Create a table of areole solutions to be solved for individual Aks and cl given stomatal distributions and cu.

In[11931]:=

```
Do[fc〚i〛 = c[Anum gdisc〚i〛, Anum gdiscl〚i〛, Ak〚i〛], {i, 1, Anum}]
(* At this point Ak is a list of variables A1,A2...A100 *)
```

In[11932]:=

```
fc;
```

Find expressions from avg ci for cc,k to feed into Farquhar model to find areole specific A (Ak)

In[11933]:=

$$\text{avgc} = \frac{1}{L} \int_0^L \text{fc} \, dz;$$

In[11934]:=

```
cck = avgc - Ak / gm;
```

#### Find expressions for fluxes of CO2 from each areole as functions of Ak and cl

In[11935]:=

$$\text{lowA} = -\frac{\phi\ \text{cD}}{1.6\ \tau}\ \partial_z\ \text{fc}\ /.\ \ z \to L;$$

In[11936]:=

$$\text{highA} = -\frac{\phi\ \text{cD}}{1.6\ \tau}\ \partial_z\ \text{fc}\ /.\ \ z \to 0;$$

#### Find expressions for Farquhar model A for each areole Avk from avg ci expressions as functions of Ak and cl and start equation list with constraint all lower fluxes sum to zero

In[11937]:=

```
Avk = Av /. cc → cck;
```

In[11938]:=

```
Ajk = Aj /. cc → cck;
```

In[11939]:=

```
EQlist = Table[0, Anum + 1];
```

In[11940]:=

```
EQlist〚1〛 = Total[lowA] == 0;
```

In[11941]:=

```
EQlist;
```

#### Add equalities between Farquhar model total assimilation per areole ‘Avk’ and total flux across upper and lower surfaces ‘highA-lowA’ (note sign convention: lower out is positive)

In[11942]:=

```
Do[ EQlist〚i + 1〛 = Min[Avk〚i〛, Ajk〚i〛] == highA〚i〛 - lowA〚i〛, {i, 1, Anum}]
seeds = Table[0, Anum + 1];
```

In[11944]:=

```
seeds〚1〛 = Transpose[{cl, cu}];
```

In[11945]:=

```
Aseed = Transpose[{Ak, At}];
```

In[11946]:=

```
Do[seeds〚i + 1〛 = Aseed〚i〛, {i, 1, Anum}];
```

#### Find solution to system for areole specific Ak and cl by equating all lower fluxes to zero<br>Loop through all ca values for A/ci curve, setting cu to ca and then solving system

#### and building table of solutions for each ca.

In[11947]:=

```
seeds;
```

In[11948]:=

```
Do[ca = calist⟦j⟧;
 EQlistcu = EQlist /. cu → calist⟦j⟧;
 seedscu = seeds /. cu → calist⟦j⟧;
 sol⟦j⟧ = FindRoot[EQlistcu, seedscu,  MaxIterations → 200], {j, 1, Length[calist]}]
```

#### Pull out particular solutions at ca=400 ‘calist[[8]]’ for all areole assimilation rates ‘Ak’ and and all areole ci gradients ‘fc.’

In[11949]:=

```
Aksol = Ak /. sol⟦8⟧ /. cu → calist⟦8⟧;
```

In[11950]:=

```
fcsol = fc /. sol⟦8⟧ /. cu → calist⟦8⟧;
```

#### Find upper and lower ci cl

In[11951]:=

```
ciUk = fcsol /. z → 0 /. cu → calist⟦8⟧;
```

In[11952]:=

```
ciLk = fcsol /. z → L /. cu → calist⟦8⟧;
```

In[11953]:=

```
clow = cl /. sol⟦8⟧ /. cu → calist⟦8⟧;
```

In[11954]:=

```
dcik = (ciUk - ciLk); (* dci for each areole *)
```

#### Find areole scale fluxes (pos is inward: sum for each leaf surface and add for total A) from cu=400 sol

In[11955]:=

$$\text{Do}\left[\text{AUk}[\![i]\!] = \frac{\text{gdisc}[\![i]\!]}{1.6}\ (\text{cu} - \text{ciUk}[\![i]\!]), \{i, 1, \text{Anum}\}\right]$$

In[11956]:=

$$\text{Do}\left[\text{ALk}[\![i]\!] = \frac{\text{gdiscl}[\![i]\!]}{1.6}\ (\text{clow} - \text{ciLk}[\![i]\!]), \{i, 1, \text{Anum}\}\right]$$

In[11957]:=

```
Do[Aktot⟦i⟧ = AUk⟦i⟧ + ALk⟦i⟧ /. cu → calist⟦8⟧, {i, 1, Anum}]
```

#### Check solution conserves CO2

##### Find average ci and cc in each individual areole

In[11958]:=

```
cikM = avgc /. sol〚8〛 /. cu → calist〚8〛;
cckM = cikM - Aksol / gm;
```

In[11960]:=

```
AvjkMcc = Table[0, Length[cckM]]
```

Out[11960]=

```
{0, 0, 0, 0, 0, 0, 0, 0, 0, 0, 0, 0, 0, 0, 0, 0, 0, 0, 0, 0, 0, 0, 0, 0,
 0, 0, 0, 0, 0, 0, 0, 0, 0, 0, 0, 0, 0, 0, 0, 0, 0, 0, 0, 0, 0, 0, 0, 0, 0,
 0, 0, 0, 0, 0, 0, 0, 0, 0, 0, 0, 0, 0, 0, 0, 0, 0, 0, 0, 0, 0, 0, 0, 0, 0,
 0, 0, 0, 0, 0, 0, 0, 0, 0, 0, 0, 0, 0, 0, 0, 0, 0, 0, 0, 0, 0, 0, 0, 0, 0, 0}
```

##### Find A for each areole based on avg cc and Av Farquhar model (should match Ak as used avg cc to drive areole model)

In[11961]:=

```
Do[AvjkMcc〚i〛 = 10^6 Min[Av, Aj] /. cc → cckM [[i]], {i, 1, Length[cckM]}]
(* areole scale Farquhar model *)
```

##### Find totals at leaf level for different representations of total A

In[11962]:=

```
10^6 Total[Aksol] / Anum (* Areole  solutions for Ak *)
```

Out[11962]=

```
21.7989
```

In[11963]:=

```
10^6 Total[Aktot] (* Sum upper and lower CO2 fluxes for each areole *)
```

Out[11963]=

```
21.7989
```

In[11964]:=

```
Total[AvjkMcc] / Anum
 (* Areole scale Farquahr model mean, should be exactly Aktot *)
```

Out[11964]=

```
21.7989
```

In[11965]:=

```
10^6 Av /. cc → Total[cckM] / Anum
   (* Farquhar model inverted at leaf scale based on average areole mean ci *)
```

Out[11965]=

```
25.1929
```

##### Check upper and lower individual areole fluxes of CO2: ‘LFA’ is total absolute

##### fluxes from lower surface as index of how out of EQ ind areoles are.

In[11966]:=

```
AUksol = Table[0, Anum];
ALksol = Table[0, Anum];
Do[AUksol〚i〛 = gdisc〚i〛/1.6 (cu - ciUk〚i〛) /. cu → calist〚8〛, {i, 1, Anum}];
Do[ALksol〚i〛 = gdiscl〚i〛/1.6 (clow - ciLk〚i〛), {i, 1, Anum}];
AUksol 10^6 Anum;
ALksol 10^6 Anum;
(AUksol + ALksol) 10^6 Anum;
Total[ALksol] (* Expected value zero *)
LFA = Total[Abs[ALksol]] 10^6
```

Out[11973]=

$9.31736 \times 10^{-21}$

Out[11974]=

3.96802

In[11975]:=

```
LFAErr = 100 LFA / (Total[(AUksol + ALksol)] 10^6 )
```

Out[11975]=

18.2029

---

### Find Ohmic Equivalent terms as observed by gas exchange

In[11976]:=

```
AkGT = Total[Aktot];
(* Gas ex measures total CO2 flux into leaf: for some experiments lower
   is net zero aso thia represents total CO2 into upper surface *)
```

##### Ohmic model ci,u based on observed upper surface gx (AkGT, gsu)

In[11977]:=

```
Ocui = cu - 1.6 AkGT / gsu /. cu → calist〚8〛
```

Out[11977]=

0.000333611

##### Ohmic ci,l based on zero lower net flux

In[11978]:=

```
Ocli = clow ;(* Ohmic lower ci*)
```

##### Delta ci from Ohmic models

In[11979]:=

```
Odci = Ocui - Ocli; (*Ohmic delta ci through leaf*)
```

#### Find Ohmic gias in water units from Parkhurst model of ci with uptake from one surface

In[11980]:=

```
ORiasc = 2 Odci / AkGT (* Ohmic IAS Res to co2 based on Parkhurst idea that for
    homogeneous uptake through thickness avg co2 mol travels half distance *)
```

Out[11980]=

```
0.777911
```

In[11981]:=

```
Ogiasc = 1 / ORiasc (* compare to giasc *)
```

Out[11981]=

```
1.28549
```

In[11982]:=

```
ORias = ORiasc / 1.6 (* Ohmic IAS Res to H2O*)
```

Out[11982]=

```
0.486195
```

In[11983]:=

```
Ogias = 1 / ORias (* Ohmic gias for water, compare to gias *)
```

Out[11983]=

```
2.05679
```

In[11984]:=

```
Oavgci = Ocui - AkGT / (3 Ogiasc)
```

Out[11984]=

```
0.000327958
```

#### Ohmic average ci and cui computed using ‘true’ reference giasc

#### State 1 only: Set giascref value to current giasc

In[11985]:=

```
OgiascRef = If[State == 1, Ogiasc, OgiascRef] (* Set ref value for remaining sims *)
```

Out[11985]=

```
1.48689
```

In[11986]:=

```
OcuiCor = clow + AkGT / (2 OgiascRef)
   (* Ohmic upper ci 'corrected' for unsat with reference state Ogiasc *)
```

Out[11986]=

```
0.000332462
```

In[11987]:=

```
OavgciRef = Ocui - AkGT / (3 OgiascRef)
   (* Ohmic avg ci using a giascref measured in first state and assumed
     constant - but if mde this correction would also correct cui, as below *)
```

Out[11987]=

```
0.000328724
```

In[11988]:=

```
OavgciCor = OcuiCor - AkGT / (3 OgiascRef)
    (* Ohmic avg ci 'corrected' for unsat with reference state giasc *)
```

Out[11988]=

```
0.000327575
```

#### Areole (true) ci measures and aggregates (mean across areoles ))

In[11989]:=

```
ciukM = Total[ciUk] / Anum;
```

In[11990]:=

```
cilkM = Total[ciLk] / Anum;
```

In[11991]:=

```
McckM = Total[cckM] / Anum ;(* mean of cc's across areoles *)
```

In[11992]:=

```
McikM = Total[cikM] / Anum; (* mean of average ci's across areoles *)
```

In[11993]:=

```
dcikM = Total[dcik] / Anum; (* average dci across all areoles *)
```

In[11994]:=

```
Mgmk = AkGT / (McikM - McckM)
```

Out[11994]=

```
0.2
```

In[11995]:=

```
Mgiasck = AkGT / (3 (ciukM - McikM))
```

Out[11995]=

```
1.57031
```

In[11996]:=

```
MgmkErr = (gm - Mgmk) / gm;
MgiasckErr = (giasc - Mgiasck) / giasc;
```

##### Inverse modeling of Ohmic avg ci, ciu, cc from true FM fed A averaged across leaf surface and true gm, giasc compared to areole mean quantities:<br>Expected to hold for all sims (Check) as products of areole specific properties with constants (gm, giasc) should be well-behaved.

In[11998]:=

```
MccAvj = cc /. FindRoot[AkGT == Min[Av, Aj], {cc, McckM}]
```

Out[11998]=

```
0.000206604
```

In[11999]:=

```
MciAvj = MccAvj + AkGT / gm
```

Out[11999]=

```
0.000315598
```

In[12000]:=
```
MciAVJErr = 100 (McikM - MciAvj) / McikM
```

Out[12000]=
```
0.538446
```

In[12001]:=
```
MciuAvj = MciAvj + AkGT / (3 giasc)
```

Out[12001]=
```
0.000320226
```

In[12002]:=
```
MciuAvjErr = 100 (ciukM - MciuAvj) / ciukM
```

Out[12002]=
```
0.530707
```

#### Ohmic gm inference based on current observed gias,c AkGT and inverted FM to get Ohmic cc (MccAv)

In[12003]:=
```
Ogm = AkGT / (Oavgci - MccAvj) (* Allows giasc to change in reponse to info about
   dci from zero net lower flux and so absorb error: expect compensates *)
```

Out[12003]=
```
0.17963
```

#### Ohmic gm from Ocui and gias,c corrected back to ref state

In[12004]:=
```
OgmRef = AkGT / (OavgciRef - MccAvj) (* using ref state from
   first run should lead to large errors as distribution changes *)
```

Out[12004]=
```
0.178504
```

#### Ohmic gm from cui walked up from cL and gias,c corrected back to ref state

In[12005]:=
```
OgmCor = AkGT / (OavgciCor - MccAvj)
```

Out[12005]=
```
0.180199
```

#### Ohmic errors relative to true areole means: This comparison is valid if areole means behave well above

In[12006]:=
```
ciAvgRefErr = 100 (MciAvj - OavgciRef) / MciAvj
   (* Percent error of average ci walked down from Ociu and ref giasc *)
```

Out[12006]=
```
-4.15892
```

In[12007]:=

```
ciAvgCorErr = 100 (MciAvj - OavgciCor) / MciAvj
   (* Percent error of average ci walked down from OciuCor and ref giasc *)
```

Out[12007]=

```
-3.79502
```

In[12008]:=

```
ciUErr = 100 (ciukM - Ocui) / ciukM
   (* Percent error of upper ci calculated gas ex vs true areole mean value *)
```

Out[12008]=

```
-3.627
```

In[12009]:=

```
ciLErr = 100 (cilkM - Ocli) / cilkM
```

Out[12009]=

```
-3.2187
```

In[12010]:=

```
ciUCorErr =
 100 (ciukM - OcuiCor) / ciukM (* Error in ciu walked up from clow with giascref *)
```

Out[12010]=

```
-3.27026
```

In[12011]:=

```
gsuErr = 100 (gsu - (1.6 AkGT / (cu - MciuAvj))) / gsu /.
  cu → calist〚8〛 (* Percent error in gsu relative to value that gives correct
    Fm expected value in OHmic calculation: gsu is true average for surface,
   but as it is variable at areole level and A is too so the ratio of the
    averages misbehaves. Suppressing as not sure makes sense to show? *)
```

Out[12011]=

```
16.7787
```

In[12012]:=

```
gsuCorErr =
 100 (gsu - (1.6 AkGT / (cu - OcuiCor))) / gsu /. cu → calist〚8〛 (*error in inferenece
    of gsu based on correcting from lower surface with ref giasc *)
```

Out[12012]=

```
1.70046
```

In[12013]:=

```
NOdci = Odci / dcikM (* cui-clow relative to true mean areole dci *)
```

Out[12013]=

```
1.22156
```

In[12014]:=

```
OgmErr = 100 (gm - Ogm) / gm
```

Out[12014]=

```
10.1849
```

In[12015]:=

```
OgmRefErr = 100 (gm - OgmRef) / gm
```

Out[12015]=

```
10.748
```

In[12016]:=

```
OgmCorErr = 100 (gm - OgmCor) / gm
```

Out[12016]=

```
9.9007
```

In[12017]:=

```
OgiascErr = 100 (giasc - Ogiasc) / giasc;
```

#### Plot A/ci results

In[12018]:=

```
fmcc = 10^-6 Table[10 i, {i, 1, 40}];
```

In[12019]:=

```
fmA = Table[0, Length[fmcc]];
```

In[12020]:=

```
Length[fmA]
```

Out[12020]=

```
40
```

In[12021]:=

```
Length
```

Out[12021]=

```
Length
```

In[12022]:=

```
Do[fmA〚i〛 = Min[Av, Aj] /. cc → fmcc〚i〛, {i, 1, Length[fmcc]}]
```

In[12023]:=

```
N[fmA]
```

Out[12023]=

{-0.0000125, $-7.5 \times 10^{-6}$, $-3.40909 \times 10^{-6}$, 0., $1.96162 \times 10^{-6}$, $3.84776 \times 10^{-6}$, $5.66269 \times 10^{-6}$, $7.41038 \times 10^{-6}$, $9.09449 \times 10^{-6}$, 0.0000107184, 0.0000122854, 0.0000137983, 0.0000152598, 0.0000166727, 0.0000179348, 0.00001875, 0.0000195, 0.0000201923, 0.0000208333, 0.0000214286, 0.0000219828, 0.0000225, 0.0000229839, 0.0000234375, 0.0000238636, 0.0000242647, 0.0000246429, 0.000025, 0.0000253378, 0.0000256579, 0.0000259615, 0.00002625, 0.0000265244, 0.0000267857, 0.0000270349, 0.0000272727, 0.0000275, 0.0000277174, 0.0000279255, 0.000028125}

In[12024]:=

```
fmAcc = Transpose[{fmcc, fmA}];
fmAccP = ListPlot[fmAcc, PlotStyle → Black, Joined → True]
 (* True Farquhar model A/ci relation at areole scale *)
```

Out[12025]=

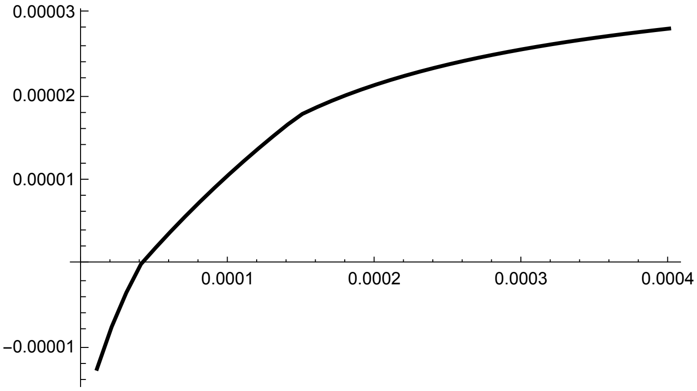


In[12026]:=

```
OciavgP = ListPlot[{{Oavgci, AkGT}}, PlotStyle → Purple]; (* find avg ci
 from PM and walking down from ciu using giasc from current state *)
```

In[12027]:=

```
OciavgPref = ListPlot[{{OavgciRef, AkGT}}, PlotStyle → Red];
(* find avg ci from PM and walking down from ciu using
 a giascref from ref state and assuming does not change. *)
```

In[12028]:=

```
OavgciPCor = ListPlot[{{OavgciCor, AkGT}}, PlotStyle → Magenta];
```

In[12029]:=

```
OcuiCorP = ListPlot[{{OcuiCor, AkGT}}, PlotStyle → Orange];
(* find ciu from PM and walking up from cil using giasc,ref from ref state. *)
```

In[12030]:=

```
OcuiP = ListPlot[{{Ocui, AkGT}}, PlotStyle → Blue]; (* gas x cui *)
```

In[12031]:=

```
McckMP = ListPlot[{{McckM, AkGT}}, PlotStyle → Green];
(* Measured A vs actual mean areole average ci*)
```

In[12032]:=

```
MccAvP = ListPlot[{{MccAv, AkGT}}, PlotStyle → Black];
(* Measured A vs FM Av inverse ci*)
```

In[12033]:=

```
Show[MccAvP, McckMP]
```

Out[12033]=

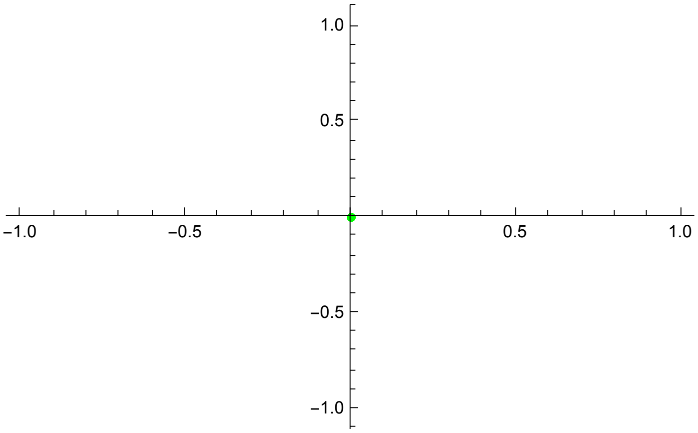


In[12034]:=

```
Show[fmAccP, OciavgP, OciavgPref, OcuiCorP, OcuiP, OavgciPCor, MccAvP]
```

Out[12034]=

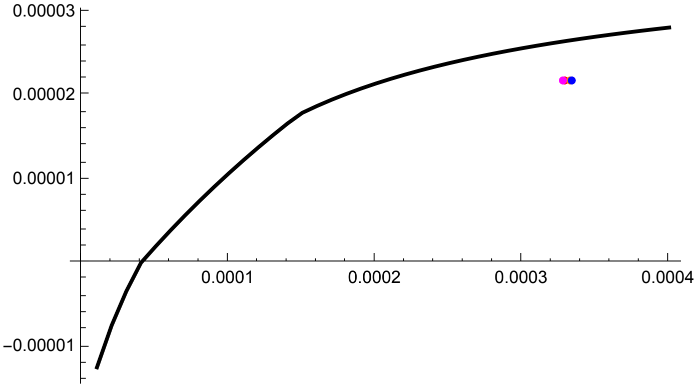


#### Scaled A/ci curves at areole scale: ‘acik’ is areole avg ci and A from solution so should follow FM; aciUk is ciU vs sum of upper and lower fluxes (should be equal to Aksol) but will show deviation from FM to extent lower fluxes non-zero.

In[12035]:=

```
Acik = Transpose[{10^6 cikM, 10^6 Aksol}];
AciUk = Transpose[{10^6 ciUk, 10^6 Anum Aktot}];
AUciUk = Transpose[{10^6 ciUk, 10^6 Anum AUksol}];
```

In[12038]:=

```
AcikP = ListPlot[Acik, PlotStyle → {Red, Thick}];
```

In[12039]:=

```
AciUkP = ListPlot[AciUk, PlotStyle → {Blue, Thick}];
```

In[12040]:=

```
AUciUkP = ListPlot[AUciUk, PlotStyle → {Magenta, Thick}];
```

In[12041]:=

```
scfmAci = Transpose[{10^6 fmcc, 10^6 fmA}];
scfmAciP = ListPlot[scfmAci, PlotStyle → {Black, Thick}, Joined → True];
(* True Farquhar model A/ci relation at areole scale *)
```

In[12043]:=

```
scOciavgPref = ListPlot[{{10^6 OavgciRef, 10^6 AkGT}},
   PlotStyle → Red, PlotMarkers → "OpenMarkers"]; (* find avg ci
 from PM and walking down from ciu using a giasc from ref state  *)
```

In[12044]:=

```
scOcuiP = ListPlot[{{10^6 Ocui, 10^6 AkGT}},
   PlotStyle → Blue, PlotMarkers → "OpenMarkers"]; (* gas x cui *)
```

In[12045]:=

```
Show[scfmAciP, AUciUkP, AciUkP, AcikP, scOcuiP,
 scOciavgPref, PlotRange → All, AxesOrigin → {0, 0},
 AxesStyle → Directive[Black, 28], ImageSize → 600, AspectRatio → 1]
```

Out[12045]=

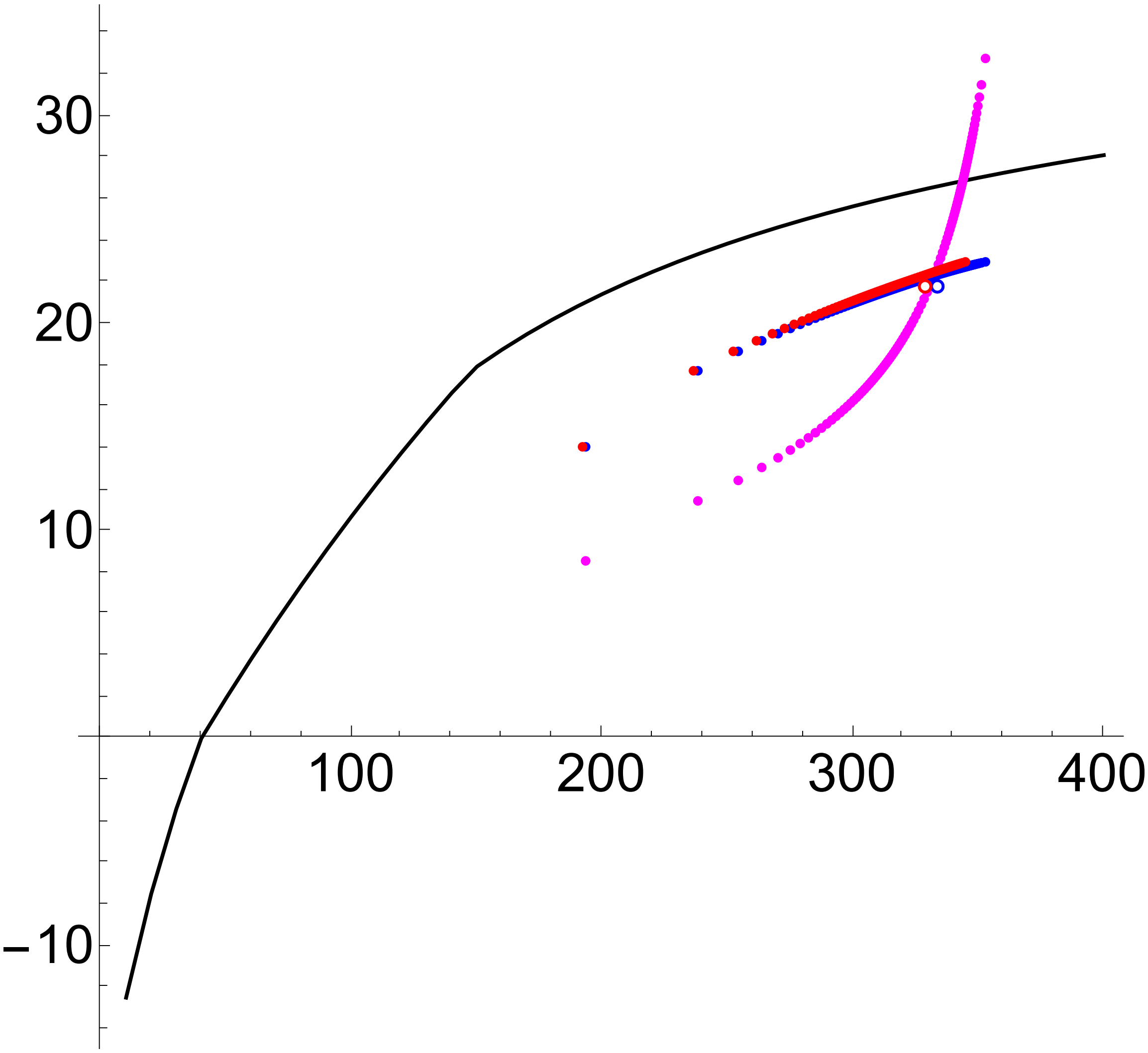

#### Build A Oci_avg curve from all solutions

In[12046]:=

```
sol〚1〛;
```

In[12047]:=

```
AllOcui = Table[0, Length[calist]];
AllOavgci = Table[0, Length[calist]];
AllAkGT = Table[0, Length[calist]];
```

In[12050]:=

```
Do[ca = calist〚j〛;
 Aksol = Ak /. sol〚j〛 /. cu → calist〚j〛;
 fcsol = fc /. sol〚j〛 /. cu → calist〚j〛;
 ciUk = fcsol /. z → 0 /. cu → calist〚j〛;
 ciLk = fcsol /. z → L /. cu → calist〚j〛;
 clow = cl /. sol〚j〛 /. cu → calist〚j〛;
 AkGT = Total[Aksol] / Anum;
 Ocui = cu - 1.6 AkGT / gsu (* Ohmic upper ci*) /. cu → calist〚j〛;
 Oavgci = Ocui - AkGT / (3 Ogiasc);
 AllOcui〚j〛 = Ocui;
 AllOavgci〚j〛 = Oavgci;
 AllAkGT〚j〛 = AkGT;
 OAciu = Transpose[{AllOcui, AllAkGT}];
 OAciavg = Transpose[{AllOavgci, AllAkGT}], {j, 1, Length[calist]}]
```

In[12051]:=

```
OAciavgP = ListPlot[OAciavg, PlotStyle → Red, Joined → True];
(* State 1 ref curve avg ci PM model and gasx cui *)
OAciuP = ListPlot[OAciu, PlotStyle → Blue, Joined → True];
(* State 1 ref curve gasx cui *)
```

#### Black line is Farquhar model and areole scale true relation, Red is gas ex A/ci based on Ohmic ci_avg using Ogiasc, Blue is Ohmic A/ciu.

In[12053]:=

```
Show[OAciuP, fmAccP, OAciavgP, PlotRange → All]
```

Out[12053]=

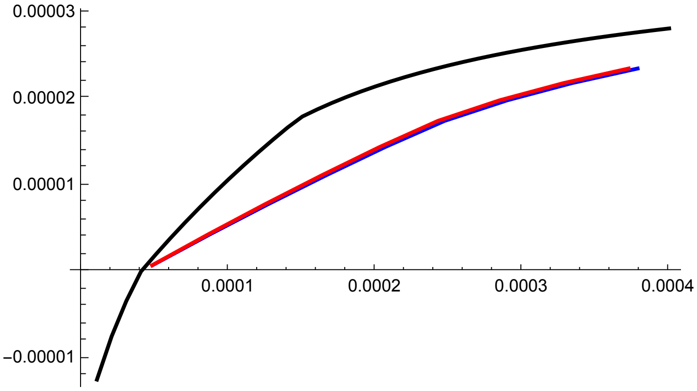


In[12054]:=

```
Egs = gsu;
```

#### Accumulate Plots: avgciAciP and ciAciP are state 1 ref curves

In[12055]:=

```
ToExpression["OAciavgP" <> ToString[Evaluate[State]] <> " = OAciavgP "];
(* Aci curve from state of choice RED *)
ToExpression["OAciuP" <> ToString[Evaluate[State]] <> " = OAciuP "];
(* Aciu curve from state of choice BLUE *)
ToExpression["fmAccP" <> ToString[Evaluate[State]] <> " = fmAccP "];
(* Aci curve Farquhar model for kth areole ci, BLACK *)
ToExpression["OciavgPref" <> ToString[Evaluate[State]] <> " = OciavgPref "];
(* Point data: A vs Ohmic(gas ex) avg ci calculated by Parkhurst
   model from Ocui and assuming giascref from state 1, RED *)
ToExpression["OciavgP" <> ToString[Evaluate[State]] <> " = OciavgP "];
(*Point data: A vs  Ohmic (gas ex) avg ci calculated
   by Parkhurst model all current state measurements, PURPLE *)
ToExpression["OavgciPCor" <> ToString[Evaluate[State]] <> " = OavgciPCor "];
(* Point data: A vs Ohmic(gas ex) avg ci calculated by Parkhurst
   model from OcuiCor and  giascref from state 1, MAGENTA *)
ToExpression["OcuiCorP" <> ToString[Evaluate[State]] <> " = OcuiCorP "]; (* Point
 data: A vs Ohmic (gas ex) upper  ci from giasc walking up from clow, Orange *)
ToExpression["OcuiP" <> ToString[Evaluate[State]] <> " = OcuiP "];
(*Point data: A vs  Ohmic (gas ex) upper  ci, BLUE *)
ToExpression["McckMP" <> ToString[Evaluate[State]] <> " = McckMP "];
(*Point data: A vs true mean areole avg ci, GREEN *)
ToExpression["MccAvP" <> ToString[Evaluate[State]] <> " = MccAvP "];
(*Point data: A vs FM Av inverse ci, BLACK *)
ToExpression["p" <> ToString[Evaluate[State]] <> " = p "];
(* Upper pdf distribution gs *)
ToExpression["pd" <> ToString[Evaluate[State]] <> " = pd "];
(* Lower pdf distribution gs *)
ToExpression["pu" <> ToString[Evaluate[State]] <> " = pu "];
(* Upper areole distribution gs *)
ToExpression["pl" <> ToString[Evaluate[State]] <> " = pl "];
(* Lower areole distribution gs *)
ToExpression["pT" <> ToString[Evaluate[State]] <> " = pT "];
(* Total areole distribution added in parallel gs
 for water loss CO2 gain  and not for inert gas transit *)
```

In[12098]:=

```
State = 5;
align = alignlist〚State〛;
(* set alighment to 1 for upper low matched to lower low gs,
or 0 for upper low matched to lower high gs *)
(* number of areoles *)
```

In[12100]:=

```
ToExpression["γu=" <> "Dsu" <> ToString[Evaluate[State]]]
```

Out[12100]=

$$1.32981\, e^{-22.2222\,(-0.8+x)^2} + 3.98942\, e^{-200.\,(-0.2+x)^2}$$

In[12101]:=

```
ToExpression["γl=" <> "Dsl" <> ToString[Evaluate[State]]]
```

Out[12101]=

$$1.32981\, e^{-22.2222\,(-0.8+x)^2} + 3.98942\, e^{-200.\,(-0.2+x)^2}$$

#### Find normalization condition: Laisk eq 4 such that y axis is proportion of all stomata/leaf area characterized by that conductance value given by the x axis

In[12102]:=

$$\text{norm} = \text{Re}\left[\int_0^\infty \gamma u \, dx\right]$$

Out[12102]=

0.999984

In[12103]:=

$$\gamma un = \gamma u / \text{norm}$$

Out[12103]=

$$1.00002 \left(1.32981\, e^{-22.2222\,(-0.8+x)^2} + 3.98942\, e^{-200.\,(-0.2+x)^2}\right)$$

In[12104]:=

$$\text{Re}\left[\int_0^\infty \gamma un \, dx\right]$$

Out[12104]=

1.

In[12105]:=

```
p = Plot[γun, {x, 0, xrange}, PlotRange → All, PlotStyle → {clist〚State〛, Thick}]
```

Out[12105]=

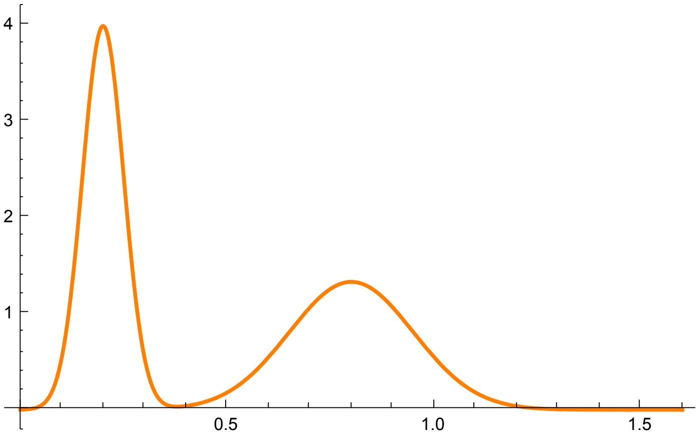


##### What is the mean values of this distribution of conductances?

In[12106]:=

$$\text{gsu} = \text{Re}\left[\int_0^{\infty} \gamma\text{un}\; x \, dx\right]$$

Out[12106]=

0.500008

#### Total Conductance two sides plus $\gamma$m (inert gas experiment): find apparent gias from inert gas experiment

##### Try to discretize gs; first find the bounding gs values from low to high that describe equal fractions of leaf area

In[12107]:=

```
Clear[y]
```

In[12108]:=

```
gint = Table[0, Anum];
```

In[12109]:=

```
areole = Table[0, Anum];
```

In[12110]:=

$$\text{Do}\Big[\text{sol} = \text{NSolve}\left[\int_0^{y} \gamma\text{un} \, dx == i / \text{Anum}, y, \text{Reals}\right];$$

```
 areole〚i〛 = i / Anum - (i - 1) / Anum;
 y = y /. sol;
 gint〚i〛 = y〚1〛;
 Clear[y], {i, 1, Anum - 1}]
```

In[12111]:=

$$\text{SolL} = \text{NSolve}\left[\int_0^y \gamma\text{un}\, dx == .99999,\ y,\ \text{Reals}\right]$$

Out[12111]=

$$\{\{y \to 1.41612\}\}$$

In[12112]:=

```
yL = y /. SolL
```

Out[12112]=

```
{1.41612}
```

In[12113]:=

```
gint〚Anum〛 = yL〚1〛
```

Out[12113]=

```
1.41612
```

#### Find the average value of gs for each of these intervals

In[12114]:=

```
gdisc = Table[0, Length[gint]];
```

In[12115]:=

$$\text{gdisc}[\![1]\!] = \text{Re}\left[\int_0^{\text{gint}[\![1]\!]} \gamma\text{un}\ x\, dx\right]$$

Out[12115]=

```
0.000791246
```

In[12116]:=

$$\text{Do}\left[\text{gdisc}[\![i]\!] = \text{Re}\left[\int_{\text{gint}[\![i-1]\!]}^{\text{gint}[\![i]\!]} \gamma\text{un}\ x\, dx\right],\ \{i, 2, \text{Anum}\}\right]$$

#### gdisc are the average conductances for each equal area patch of areole (1/L): sum them up to find the global average (equal weights add to 1)

In[12117]:=

$$\sum_{i=1}^{\text{Anum}} \text{gdisc}[\![i]\!]$$

Out[12117]=

```
0.499994
```

### Lower surface

#### Find normalization condition: Laisk eq 4 such that y axis is proportion of all stomata/leaf area characterized by that conductance value given by the x axis

In[12118]:=

$$\mathbf{norm = Re\left[\int_0^\infty \gamma l \, dx\right]}$$

Out[12118]=

0.999984

In[12119]:=

$$\mathbf{\gamma ln = \gamma l / norm}$$

Out[12119]=

$$1.00002 \left(1.32981\, e^{-22.2222\,(-0.8+x)^2} + 3.98942\, e^{-200.\,(-0.2+x)^2}\right)$$

In[12120]:=

$$\mathbf{Re\left[\int_0^\infty \gamma ln \, dx\right]}$$

Out[12120]=

1.

In[12121]:=

```
pd = Plot[-γln, {x, 0, xrange}, PlotStyle → {clist〚State〛, Thick}, PlotRange → All]
```

Out[12121]=

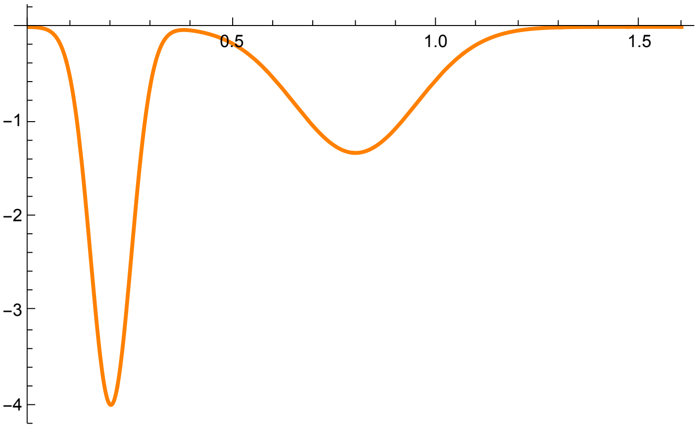


#### What is the mean values of this distribution of conductances?

In[12122]:=

$$\mathbf{gsl = Re\left[\int_0^\infty \gamma ln \, x \, dx\right]}$$

Out[12122]=

0.500008

#### Try to discretize gs; first find the bounding gs values from low to high that describe equal fractions of leaf area

In[12123]:=

```
Clear[y]
```

In[12124]:=

```
gintl = Table[0, Anum];
```

In[12125]:=

```
areole = Table[0, Anum];
```

In[12126]:=

```
Do[sol = NSolve[∫_0^y γln ⅆx == i / Anum, y, Reals];
 areole〚i〛 = i / Anum - (i - 1) / Anum;
 y = y /. sol;
 gintl〚i〛 = y〚1〛;
 Clear[y], {i, 1, Anum - 1}]
```

In[12127]:=

```
SolL = NSolve[∫_0^y γln ⅆx == .99999, y, Reals]
```

Out[12127]=

```
{{y → 1.41612}}
```

In[12128]:=

```
yL = y /. SolL
```

Out[12128]=

```
{1.41612}
```

In[12129]:=

```
gintl〚Anum〛 = yL〚1〛
```

Out[12129]=

```
1.41612
```

#### Find the average value of gs for each of these intervals

In[12130]:=

```
gdiscL = Table[0, Length[gint]];
```

In[12131]:=

```
gdiscl = Table[0, Length[gint]];
```

In[12132]:=

```
gdiscL〚1〛 = Re[∫_0^gintl〚1〛 γln x ⅆx]
```

Out[12132]=

```
0.000791246
```

In[12133]:=

```
Do[gdiscL〚i〛 = Re[∫_gintl〚i-1〛^gintl〚i〛 γln x ⅆx], {i, 2, Anum}]
```

gdisc are the average conductances for each equal area patch of areole (1/L): sum them up to find the global average (equal weights add to 1)

In[12134]:=

$$\sum_{i=1}^{\text{Anum}} \text{gdiscL}[\![i]\!]$$

Out[12134]=

0.499994

Both gdisc gdiscL run low to high: To invert gdiscl for unaligned, or preserve order for aligned

In[12135]:=

```
If[align ≠ 1, Do[gdiscl⟦i + 1⟧ = gdiscL⟦Anum – i⟧, {i, 0, Anum – 1}], gdiscl = gdiscL];
```

Find $\gamma$ta, the total true conductance of each areole as seen by an inert gas transiting across leaf

In[12136]:=

```
γta = Table[0, Anum];
```

In[12137]:=

$$\text{Do}\left[\gamma\text{ta}[\![i]\!] = \frac{1}{\frac{1}{\text{gdisc}[\![i]\!]} + \frac{\text{Anum}}{\gamma\text{m}} + \frac{1}{\text{gdiscl}[\![i]\!]}}, \{i, 1, \text{Anum}\}\right]$$

Sum total conductances of each areole in parallel across leaf to find total leaf conductance as for inert gas,
and also sum the stomatal (surface) conductances of each areole for each surface, and then use these to find the conventional Ohmic definition of whole leaf gm [1/gm=1/gt-1/gsu-1/gsl], gmd (as opposed to the true value, $\gamma$m):

In[12138]:=

$$\gamma\text{td} = \sum_{i=1}^{\text{Anum}} \gamma\text{ta}[\![i]\!] \,;$$

In[12139]:=

$$\text{gsu} = \sum_{i=1}^{\text{Anum}} \text{gdisc}[\![i]\!] \,;$$

In[12140]:=

$$\text{gsl} = \sum_{i=1}^{\text{Anum}} \text{gdiscl}[\![i]\!] \,;$$

In[12141]:=

```
gst = 1 / (1 / gsu + 1 / gsl);
```

In[12142]:=

$$\text{gmd} = \frac{1}{\frac{1}{\gamma\text{td}} - \frac{1}{\text{gsu}} - \frac{1}{\text{gsl}}};$$

##### Plot areole by areole conductances: upper, lower total (in parallel for CO2 uptake, not inert gas transport)

In[12143]:=

```
pu = ListPlot[Anum * gdisc, PlotStyle → clist〚State〛];
```

In[12144]:=

```
pl = ListPlot[Anum * gdiscl, PlotStyle → clist〚State〛];
```

In[12145]:=

```
gdiscT = Table[0, Anum];
```

In[12146]:=

```
Do[gdiscT〚i〛 = Anum (gdisc〚i〛 + gdiscl〚i〛), {i, 1, Anum}]
```

In[12147]:=

```
pT = ListPlot[gdiscT, PlotStyle → clist〚State〛];
```

##### Describe normalized dispersion of areole conductances around mean for each surface

In[12148]:=

```
sqergsu = Table[0, Anum];
sqergsl = Table[0, Anum];
```

In[12150]:=

```
Do[sqergsu〚i〛 = (Anum gdisc〚i〛 - gsu)^2, {i, 1, Anum}]
```

In[12151]:=

```
Do[sqergsl〚i〛 = (Anum gdiscl〚i〛 - gsl)^2, {i, 1, Anum}]
```

In[12152]:=

```
RMSEU = Sqrt[Total[sqergsu] / Anum];
```

In[12153]:=

```
RMSEL = Sqrt[Total[sqergsl] / Anum];
```

In[12154]:=

```
NRMSEU = RMSEU / gsu;
NRMSEL = RMSEL / gsl;
```

---

#### Calculations of areole by areole A for Wong exp with net A from lower cuvette zero

As vcmax is scaled to whole leaf, need to solve each areole as if it were a whole leaf: gs is re-normalized to whole leaf by Anum, and when totaling Ak to find gas exchange observed value (whole leaf) divide total by Anum.

Two ways to solve:
1. For Wong exp, simultaneously fit co2 in lower cuvette ‘cl’ and all Ak subject to constraint that sum of all lower co2 fluxes “Alow’ is zero. Ak is areole assimilation, Alow and Ahigh are the co2 fluxes across lower and upper areole surfaces.
2. For cuvette with lower cl known.

#### Declare variables

In[12156]:=

```
Ak = Table[Symbol["A" <> ToString[i]], {i, Anum}];
```

In[12157]:=

```
Avk = Table[0, Length[Anum]];
```

In[12158]:=

```
solk = Table[0, Anum];
ciUk = Table[0, Anum];
ciLk = Table[0, Anum];
AUk = Table[0, Anum];
ALk = Table[0, Anum];
At = Table[Atot, Length[Ak]];
Aktot = Table[0, Anum];
lowA = Table[0, Anum];
highA = Table[0, Anum];
avgc = Table[0, Anum];
cck = Table[0, Anum];
fc = Table[0, Anum];
sol = Table[0, Length[calist]]
```

Out[12170]=

```
{0, 0, 0, 0, 0, 0, 0, 0, 0}
```

Create a table of areole solutions to be solved for individual Aks and cl given stomatal distributions and cu.

In[12171]:=

```
Do[fc〚i〛 = c[Anum gdisc〚i〛, Anum gdiscl〚i〛, Ak〚i〛], {i, 1, Anum}]
(* At this point Ak is a list of variables A1,A2...A100 *)
```

In[12172]:=

```
fc;
```

Find expressions from avg ci for cc,k to feed into Farquhar model to find areole specific A (Ak)

In[12173]:=

$$\text{avgc} = \frac{1}{L} \int_0^L \text{fc} \, dz;$$

In[12174]:=

```
cck = avgc - Ak / gm;
```

#### Find expressions for fluxes of CO2 from each areole as functions of Ak and cl

In[12175]:=

$$\text{lowA} = -\frac{\phi\, \text{cD}}{1.6\, \tau}\, \partial_z\, \text{fc} \;/.\; z \to L;$$

In[12176]:=

$$\text{highA} = -\frac{\phi\, \text{cD}}{1.6\, \tau}\, \partial_z\, \text{fc} \;/.\; z \to 0;$$

#### Find expressions for Farquhar model A for each areole Avk from avg ci expressions as functions of Ak and cl and start equation list with constraint all lower fluxes sum to zero

In[12177]:=

```
Avk = Av /. cc → cck;
```

In[12178]:=

```
Ajk = Aj /. cc → cck;
```

In[12179]:=

```
EQlist = Table[0, Anum + 1];
```

In[12180]:=

```
EQlist〚1〛 = Total[lowA] == 0;
```

In[12181]:=

```
EQlist;
```

#### Add equalities between Farquhar model total assimilation per areole ‘Avk’ and total flux across upper and lower surfaces ‘highA-lowA’ (note sign convention: lower out is positive)

In[12182]:=

```
Do[ EQlist〚i + 1〛 = Min[Avk〚i〛, Ajk〚i〛] == highA〚i〛 - lowA〚i〛, {i, 1, Anum}]
seeds = Table[0, Anum + 1];
```

In[12184]:=

```
seeds〚1〛 = Transpose[{cl, cu}];
```

In[12185]:=

```
Aseed = Transpose[{Ak, At}];
```

In[12186]:=

```
Do[seeds〚i + 1〛 = Aseed〚i〛, {i, 1, Anum}];
```

#### Find solution to system for areole specific Ak and cl by equating all lower fluxes to zero<br>Loop through all ca values for A/ci curve, setting cu to ca and then solving system

#### and building table of solutions for each ca.

In[12187]:=

```
seeds;
```

In[12188]:=

```
Do[ca = calist〚j〛;
 EQlistcu = EQlist /. cu → calist〚j〛;
 seedscu = seeds /. cu → calist〚j〛;
 sol〚j〛 = FindRoot[EQlistcu, seedscu, MaxIterations → 200], {j, 1, Length[calist]}]
```

#### Pull out particular solutions at ca=400 ‘calist[[8]]’ for all areole assimilation rates ‘Ak’ and and all areole ci gradients ‘fc.’

In[12189]:=

```
Aksol = Ak /. sol〚8〛 /. cu → calist〚8〛;
```

In[12190]:=

```
fcsol = fc /. sol〚8〛 /. cu → calist〚8〛;
```

#### Find upper and lower ci cl

In[12191]:=

```
ciUk = fcsol /. z → 0 /. cu → calist〚8〛;
```

In[12192]:=

```
ciLk = fcsol /. z → L /. cu → calist〚8〛;
```

In[12193]:=

```
clow = cl /. sol〚8〛 /. cu → calist〚8〛;
```

In[12194]:=

```
dcik = (ciUk - ciLk); (* dci for each areole *)
```

#### Find areole scale fluxes (pos is inward: sum for each leaf surface and add for total A) from cu=400 sol

In[12195]:=

$$\text{Do}\left[\text{AUk}[\![i]\!] = \frac{\text{gdisc}[\![i]\!]}{1.6}\,(\text{cu} - \text{ciUk}[\![i]\!]), \{i, 1, \text{Anum}\}\right]$$

In[12196]:=

$$\text{Do}\left[\text{ALk}[\![i]\!] = \frac{\text{gdiscl}[\![i]\!]}{1.6}\,(\text{clow} - \text{ciLk}[\![i]\!]), \{i, 1, \text{Anum}\}\right]$$

In[12197]:=

```
Do[Aktot〚i〛 = AUk〚i〛 + ALk〚i〛 /. cu → calist〚8〛, {i, 1, Anum}]
```

#### Check solution conserves CO2

##### Find average ci and cc in each individual areole

In[12198]:=

```
cikM = avgc /. sol〚8〛 /. cu → calist〚8〛;
cckM = cikM - Aksol / gm;
```

In[12200]:=

```
AvjkMcc = Table[0, Length[cckM]]
```

Out[12200]=

```
{0, 0, 0, 0, 0, 0, 0, 0, 0, 0, 0, 0, 0, 0, 0, 0, 0, 0, 0, 0, 0, 0, 0, 0,
 0, 0, 0, 0, 0, 0, 0, 0, 0, 0, 0, 0, 0, 0, 0, 0, 0, 0, 0, 0, 0, 0, 0, 0, 0,
 0, 0, 0, 0, 0, 0, 0, 0, 0, 0, 0, 0, 0, 0, 0, 0, 0, 0, 0, 0, 0, 0, 0, 0, 0,
 0, 0, 0, 0, 0, 0, 0, 0, 0, 0, 0, 0, 0, 0, 0, 0, 0, 0, 0, 0, 0, 0, 0, 0, 0, 0}
```

##### Find A for each areole based on avg cc and Av Farquhar model (should match Ak as used avg cc to drive areole model)

In[12201]:=

```
Do[AvjkMcc〚i〛 = 10^6 Min[Av, Aj] /. cc → cckM [[i]], {i, 1, Length[cckM]}]
(* areole scale Farquhar model *)
```

##### Find totals at leaf level for different representations of total A

In[12202]:=

```
10^6 Total[Aksol] / Anum (* Areole  solutions for Ak *)
```

Out[12202]=

```
21.2732
```

In[12203]:=

```
10^6 Total[Aktot] (* Sum upper and lower CO2 fluxes for each areole *)
```

Out[12203]=

```
21.2732
```

In[12204]:=

```
Total[AvjkMcc] / Anum
 (* Areole scale Farquahr model mean, should be exactly Aktot *)
```

Out[12204]=

```
21.2732
```

In[12205]:=

```
10^6 Av /. cc → Total[cckM] / Anum
   (* Farquhar model inverted at leaf scale based on average areole mean ci *)
```

Out[12205]=

```
24.2427
```

##### Check upper and lower individual areole fluxes of CO2: ‘LFA’ is total absolute

##### fluxes from lower surface as index of how out of EQ ind areoles are.

In[12206]:=

```
AUksol = Table[0, Anum];
ALksol = Table[0, Anum];
Do[AUksol〚i〛 = gdisc〚i〛/1.6 (cu - ciUk〚i〛) /. cu → calist〚8〛, {i, 1, Anum}];
Do[ALksol〚i〛 = gdiscl〚i〛/1.6 (clow - ciLk〚i〛), {i, 1, Anum}];
AUksol 10^6 Anum;
ALksol 10^6 Anum;
(AUksol + ALksol) 10^6 Anum;
Total[ALksol] (* Expected value zero *)
LFA = Total[Abs[ALksol]] 10^6
```

Out[12213]=

$8.47033 \times 10^{-22}$

Out[12214]=

5.32484

In[12215]:=

```
LFAErr = 100 LFA / (Total[(AUksol + ALksol)] 10^6 )
```

Out[12215]=

25.0308

---

#### Find Ohmic Equivalent terms as observed by gas exchange

In[12216]:=

```
AkGT = Total[Aktot];
(* Gas ex measures total CO2 flux into leaf: for some experiments lower
   is net zero aso thia represents total CO2 into upper surface *)
```

##### Ohmic model ci,u based on observed upper surface gx (AkGT, gsu)

In[12217]:=

```
Ocui = cu - 1.6 AkGT / gsu /. cu → calist〚8〛
```

Out[12217]=

0.000331925

##### Ohmic ci,l based on zero lower net flux

In[12218]:=

```
Ocli = clow ;(* Ohmic lower ci*)
```

##### Delta ci from Ohmic models

In[12219]:=

```
Odci = Ocui - Ocli; (*Ohmic delta ci through leaf*)
```

#### Find Ohmic gias in water units from Parkhurst model of ci with uptake from one surface

In[12220]:=

```
ORiasc = 2 Odci / AkGT (* Ohmic IAS Res to co2 based on Parkhurst idea that for
    homogeneous uptake through thickness avg co2 mol travels half distance *)
```

Out[12220]=

```
0.879593
```

In[12221]:=

```
Ogiasc = 1 / ORiasc (* compare to giasc *)
```

Out[12221]=

```
1.13689
```

In[12222]:=

```
ORias = ORiasc / 1.6 (* Ohmic IAS Res to H2O*)
```

Out[12222]=

```
0.549746
```

In[12223]:=

```
Ogias = 1 / ORias (* Ohmic gias for water, compare to gias *)
```

Out[12223]=

```
1.81902
```

In[12224]:=

```
Oavgci = Ocui - AkGT / (3 Ogiasc)
```

Out[12224]=

```
0.000325688
```

#### Ohmic average ci and cui computed using ‘true’ reference giasc

#### State 1 only: Set giascref value to current giasc

In[12225]:=

```
OgiascRef = If[State == 1, Ogiasc, OgiascRef] (* Set ref value for remaining sims *)
```

Out[12225]=

```
1.48689
```

In[12226]:=

```
OcuiCor = clow + AkGT / (2 OgiascRef)
   (* Ohmic upper ci 'corrected' for unsat with reference state Ogiasc *)
```

Out[12226]=

```
0.000329723
```

In[12227]:=

```
OavgciRef = Ocui - AkGT / (3 OgiascRef)
   (* Ohmic avg ci using a giascref measured in first state and assumed
     constant - but if mde this correction would also correct cui, as below *)
```

Out[12227]=

```
0.000327156
```

In[12228]:=
```
OavgciCor = OcuiCor - AkGT / (3 OgiascRef)
    (* Ohmic avg ci 'corrected' for unsat with reference state giasc *)
```

Out[12228]=
```
0.000324954
```

#### Areole (true) ci measures and aggregates (mean across areoles ))

In[12229]:=
```
ciukM = Total[ciUk] / Anum;
```

In[12230]:=
```
cilkM = Total[ciLk] / Anum;
```

In[12231]:=
```
McckM = Total[cckM] / Anum ;(* mean of cc's across areoles *)
```

In[12232]:=
```
McikM = Total[cikM] / Anum; (* mean of average ci's across areoles *)
```

In[12233]:=
```
dcikM = Total[dcik] / Anum; (* average dci across all areoles *)
```

In[12234]:=
```
Mgmk = AkGT / (McikM - McckM)
```

Out[12234]=
```
0.2
```

In[12235]:=
```
Mgiasck = AkGT / (3 (ciukM - McikM))
```

Out[12235]=
```
1.57031
```

In[12236]:=
```
MgmkErr = (gm - Mgmk) / gm;
MgiasckErr = (giasc - Mgiasck) / giasc;
```

##### Inverse modeling of Ohmic avg ci, ciu, cc from true FM fed A averaged across leaf surface and true gm, giasc compared to areole mean quantities: Expected to hold for all sims (Check) as products of areole specific properties with constants (gm, giasc) should be well-behaved.

In[12238]:=
```
MccAvj = cc /. FindRoot[AkGT == Min[Av, Aj], {cc, McckM}]
```

Out[12238]=
```
0.000197319
```

In[12239]:=
```
MciAvj = MccAvj + AkGT / gm
```

Out[12239]=
```
0.000303684
```

In[12240]:=

```
MciAVJErr = 100 (McikM - MciAvj) / McikM
```

Out[12240]=

```
0.853511
```

In[12241]:=

```
MciuAvj = MciAvj + AkGT / (3 giasc)
```

Out[12241]=

```
0.0003082
```

In[12242]:=

```
MciuAvjErr = 100 (ciukM - MciuAvj) / ciukM
```

Out[12242]=

```
0.841111
```

#### Ohmic gm inference based on current observed gias,c AkGT and inverted FM to get Ohmic cc (MccAv)

In[12243]:=

```
Ogm = AkGT / (Oavgci - MccAvj) (* Allows giasc to change in reponse to info about
   dci from zero net lower flux and so absorb error: expect compensates *)
```

Out[12243]=

```
0.165719
```

#### Ohmic gm from Ocui and gias,c corrected back to ref state

In[12244]:=

```
OgmRef = AkGT / (OavgciRef - MccAvj) (* using ref state from
   first run should lead to large errors as distribution changes *)
```

Out[12244]=

```
0.163845
```

#### Ohmic gm from cui walked up from cL and gias,c corrected back to ref state

In[12245]:=

```
OgmCor = AkGT / (OavgciCor - MccAvj)
```

Out[12245]=

```
0.166672
```

#### Ohmic errors relative to true areole means: This comparison is valid if areole means behave well above

In[12246]:=

```
ciAvgRefErr = 100 (MciAvj - OavgciRef) / MciAvj
   (* Percent error of average ci walked down from Ociu and ref giasc *)
```

Out[12246]=

```
-7.7289
```

In[12247]:=

```
ciAvgCorErr = 100 (MciAvj - OavgciCor) / MciAvj
   (* Percent error of average ci walked down from OciuCor and ref giasc *)
```

Out[12247]=

```
-7.00371
```

In[12248]:=

```
ciUErr = 100 (ciukM - Ocui) / ciukM
   (* Percent error of upper ci calculated gas ex vs true areole mean value *)
```

Out[12248]=

```
-6.792
```

In[12249]:=

```
ciLErr = 100 (cilkM - Ocli) / cilkM
```

Out[12249]=

```
-6.09398
```

In[12250]:=

```
ciUCorErr =
 100 (ciukM - OcuiCor) / ciukM (* Error in ciu walked up from clow with giascref *)
```

Out[12250]=

```
-6.08344
```

In[12251]:=

```
gsuErr = 100 (gsu - (1.6 AkGT / (cu - MciuAvj))) / gsu /.
  cu → calist⟦8⟧ (* Percent error in gsu relative to value that gives correct
    Fm expected value in OHmic calculation: gsu is true average for surface,
   but as it is variable at areole level and A is too so the ratio of the
    averages misbehaves. Suppressing as not sure makes sense to show? *)
```

Out[12251]=

```
25.8441
```

In[12252]:=

```
gsuCorErr =
 100 (gsu - (1.6 AkGT / (cu - OcuiCor))) / gsu /. cu → calist⟦8⟧ (*error in inferenece
    of gsu based on correcting from lower surface with ref giasc *)
```

Out[12252]=

```
3.13373
```

In[12253]:=

```
NOdci = Odci / dcikM (* cui-clow relative to true mean areole dci *)
```

Out[12253]=

```
1.38124
```

In[12254]:=

```
OgmErr = 100 (gm - Ogm) / gm
```

Out[12254]=

```
17.1406
```

In[12255]:=

```
OgmRefErr = 100 (gm - OgmRef) / gm
```

Out[12255]=

```
18.0776
```

In[12256]:=

```
OgmCorErr = 100 (gm - OgmCor) / gm
```

Out[12256]=

```
16.6641
```

In[12257]:=

```
OgiascErr = 100 (giasc - Ogiasc) / giasc;
```

#### Plot A/ci results

In[12258]:=

```
fmcc = 10^-6 Table[10 i, {i, 1, 40}];
```

In[12259]:=

```
fmA = Table[0, Length[fmcc]];
```

In[12260]:=

```
Length[fmA]
```

Out[12260]=

```
40
```

In[12261]:=

```
Length
```

Out[12261]=

```
Length
```

In[12262]:=

```
Do[fmA〚i〛 = Min[Av, Aj] /. cc → fmcc〚i〛, {i, 1, Length[fmcc]}]
```

In[12263]:=

```
N[fmA]
```

Out[12263]=

{-0.0000125, $-7.5 \times 10^{-6}$, $-3.40909 \times 10^{-6}$, 0., $1.96162 \times 10^{-6}$, $3.84776 \times 10^{-6}$,
$5.66269 \times 10^{-6}$, $7.41038 \times 10^{-6}$, $9.09449 \times 10^{-6}$, 0.0000107184, 0.0000122854,
0.0000137983, 0.0000152598, 0.0000166727, 0.0000179348, 0.00001875, 0.0000195,
0.0000201923, 0.0000208333, 0.0000214286, 0.0000219828, 0.0000225, 0.0000229839,
0.0000234375, 0.0000238636, 0.0000242647, 0.0000246429, 0.000025, 0.0000253378,
0.0000256579, 0.0000259615, 0.00002625, 0.0000265244, 0.0000267857,
0.0000270349, 0.0000272727, 0.0000275, 0.0000277174, 0.0000279255, 0.000028125}

In[12264]:=

```
fmAcc = Transpose[{fmcc, fmA}];
fmAccP = ListPlot[fmAcc, PlotStyle → Black, Joined → True]
 (* True Farquhar model A/ci relation at areole scale *)
```

Out[12265]=

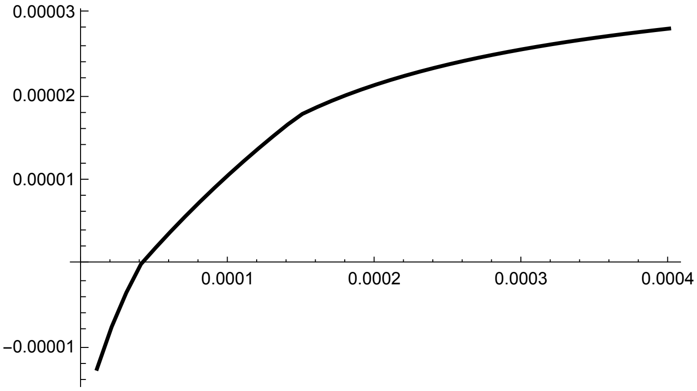


In[12266]:=

```
OciavgP = ListPlot[{{Oavgci, AkGT}}, PlotStyle → Purple]; (* find avg ci
 from PM and walking down from ciu using giasc from current state *)
```

In[12267]:=

```
OciavgPref = ListPlot[{{OavgciRef, AkGT}}, PlotStyle → Red];
(* find avg ci from PM and walking down from ciu using
 a giascref from ref state and assuming does not change. *)
```

In[12268]:=

```
OavgciPCor = ListPlot[{{OavgciCor, AkGT}}, PlotStyle → Magenta];
```

In[12269]:=

```
OcuiCorP = ListPlot[{{OcuiCor, AkGT}}, PlotStyle → Orange];
(* find ciu from PM and walking up from cil using giasc,ref from ref state. *)
```

In[12270]:=

```
OcuiP = ListPlot[{{Ocui, AkGT}}, PlotStyle → Blue]; (* gas x cui *)
```

In[12271]:=

```
McckMP = ListPlot[{{McckM, AkGT}}, PlotStyle → Green];
(* Measured A vs actual mean areole average ci*)
```

In[12272]:=

```
MccAvP = ListPlot[{{MccAv, AkGT}}, PlotStyle → Black];
(* Measured A vs FM Av inverse ci*)
```

In[12273]:=

```
Show[MccAvP, McckMP]
```

Out[12273]=

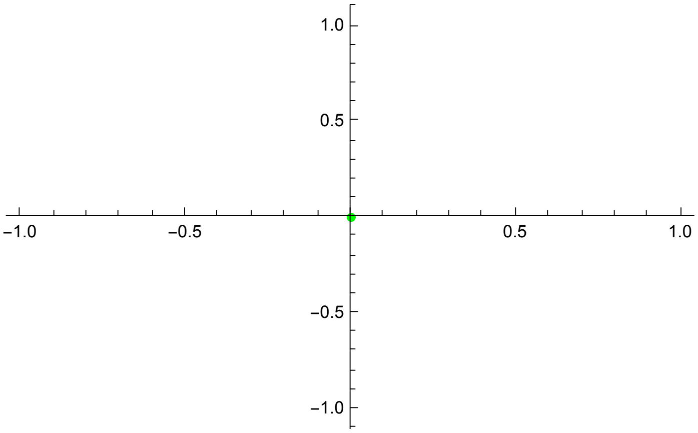


In[12274]:=

```
Show[fmAccP, OciavgP, OciavgPref, OcuiCorP, OcuiP, OavgciPCor, MccAvP]
```

Out[12274]=

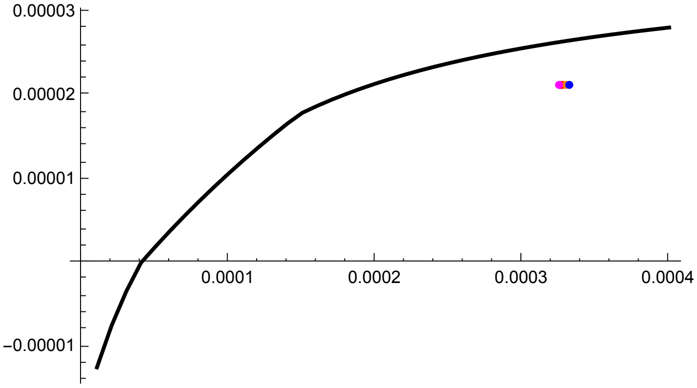


#### Scaled A/ci curves at areole scale: ‘acik’ is areole avg ci and A from solution so should follow FM; aciUk is ciU vs sum of upper and lower fluxes (should be equal to Aksol) but will show deviation from FM to extent lower fluxes non-zero.

In[12275]:=

```
Acik = Transpose[{10^6 cikM, 10^6 Aksol}];
AciUk = Transpose[{10^6 ciUk, 10^6 Anum Aktot}];
AUciUk = Transpose[{10^6 ciUk, 10^6 Anum AUksol}];
```

In[12278]:=

```
AcikP = ListPlot[Acik, PlotStyle → {Red, Thick}];
```

In[12279]:=

```
AciUkP = ListPlot[AciUk, PlotStyle → {Blue, Thick}];
```

In[12280]:=

```
AUciUkP = ListPlot[AUciUk, PlotStyle → {Magenta, Thick}];
```

In[12281]:=

```
scfmAci = Transpose[{10^6 fmcc, 10^6 fmA}];
scfmAciP = ListPlot[scfmAci, PlotStyle → {Black, Thick}, Joined → True];
(* True Farquhar model A/ci relation at areole scale *)
```

In[12283]:=

```
scOciavgPref = ListPlot[{{10^6 OavgciRef, 10^6 AkGT}},
   PlotStyle → Red, PlotMarkers → "OpenMarkers"]; (* find avg ci
 from PM and walking down from ciu using a giasc from ref state  *)
```

In[12284]:=

```
scOcuiP = ListPlot[{{10^6 Ocui, 10^6 AkGT}},
   PlotStyle → Blue, PlotMarkers → "OpenMarkers"]; (* gas x cui *)
```

In[12285]:=

```
Show[scfmAciP, AUciUkP, AciUkP, AcikP, scOcuiP,
 scOciavgPref, PlotRange → All, AxesOrigin → {0, 0},
 AxesStyle → Directive[Black, 28], ImageSize → 600, AspectRatio → 1]
```

Out[12285]=

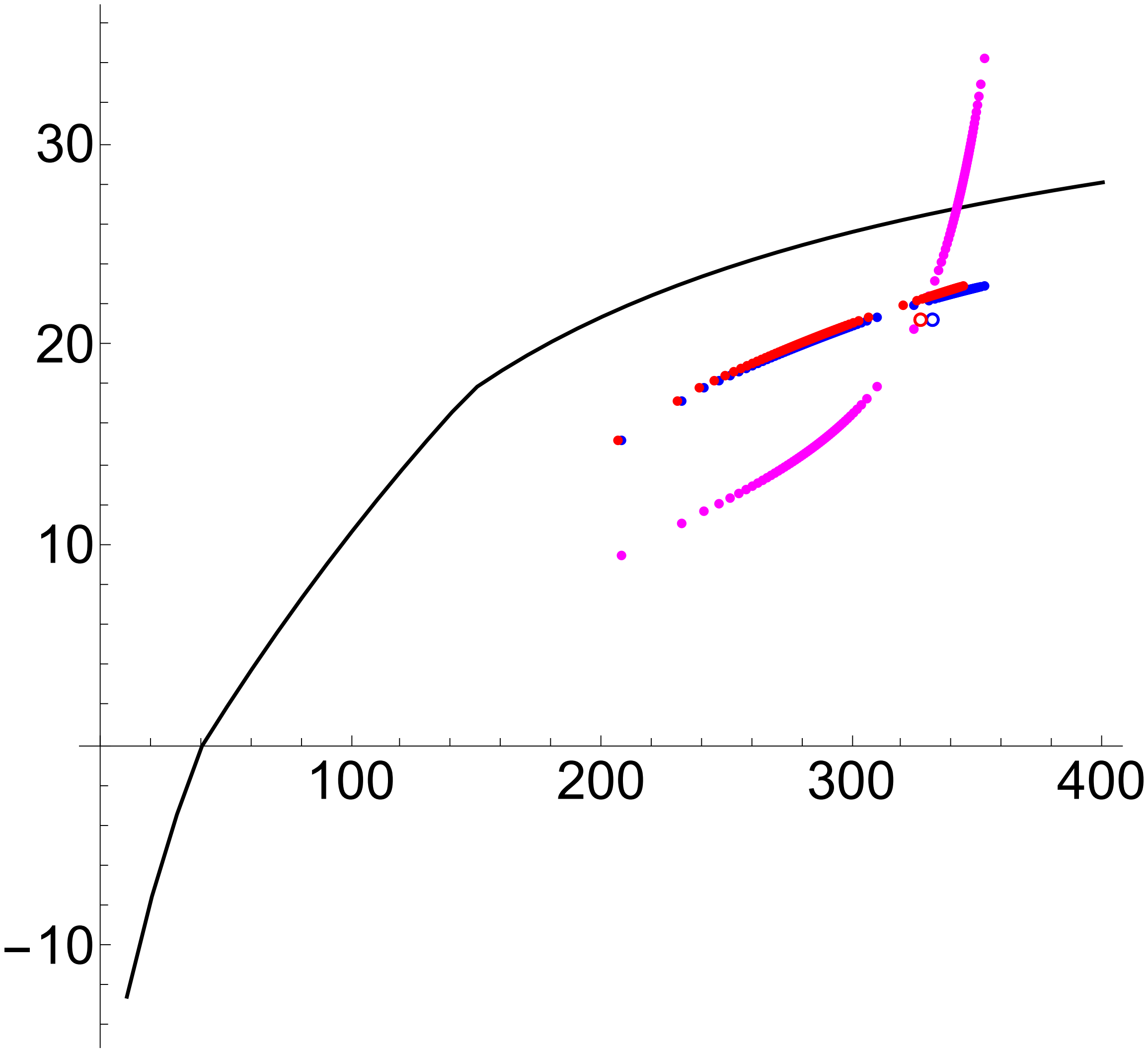

#### Build A Oci_avg curve from all solutions

In[12286]:=

```
sol〚1〛;
```

In[12287]:=

```
AllOcui = Table[0, Length[calist]];
AllOavgci = Table[0, Length[calist]];
AllAkGT =  Table[0, Length[calist]];
```

In[12290]:=

```
Do[ca = calist〚j〛;
 Aksol = Ak /. sol〚j〛 /. cu → calist〚j〛;
 fcsol = fc /. sol〚j〛 /. cu → calist〚j〛;
 ciUk = fcsol /. z → 0 /. cu → calist〚j〛;
 ciLk = fcsol /. z → L /. cu → calist〚j〛;
 clow = cl /. sol〚j〛 /. cu → calist〚j〛;
 AkGT = Total[Aksol] / Anum;
 Ocui = cu - 1.6 AkGT / gsu (* Ohmic upper ci*) /. cu → calist〚j〛;
 Oavgci = Ocui - AkGT / (3 Ogiasc);
 AllOcui〚j〛 = Ocui;
 AllOavgci〚j〛 = Oavgci;
 AllAkGT〚j〛 = AkGT;
 OAciu =  Transpose[{AllOcui, AllAkGT}];
 OAciavg = Transpose[{AllOavgci, AllAkGT}], {j, 1, Length[calist]}]
```

In[12291]:=

```
OAciavgP = ListPlot[OAciavg, PlotStyle → Red, Joined → True];
(* State 1 ref curve avg ci PM model and gasx cui *)
OAciuP = ListPlot[OAciu, PlotStyle → Blue, Joined → True];
(* State 1 ref curve gasx cui *)
```

#### Black line is Farquhar model and areole scale true relation, Red is gas ex A/ci based on Ohmic ci_avg using Ogiasc, Blue is Ohmic A/ciu.

In[12293]:=

```
Show[OAciuP, fmAccP, OAciavgP, PlotRange → All]
```

Out[12293]=

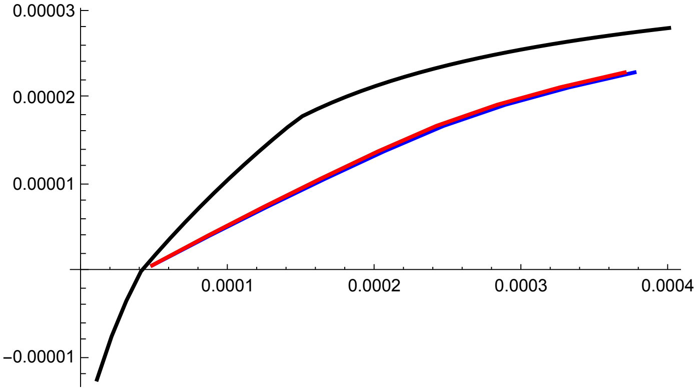


In[12294]:=

```
Egs = gsu;
```

#### Accumulate Plots: avgciAciP and ciAciP are state 1 ref curves

In[12295]:=

```
ToExpression["OAciavgP" <> ToString[Evaluate[State]] <> " = OAciavgP "];
(* Aci curve from state of choice RED *)
ToExpression["OAciuP" <> ToString[Evaluate[State]] <> " = OAciuP "];
(* Aciu curve from state of choice BLUE *)
ToExpression["fmAccP" <> ToString[Evaluate[State]] <> " = fmAccP "];
(* Aci curve Farquhar model for kth areole ci, BLACK *)
ToExpression["OciavgPref" <> ToString[Evaluate[State]] <> " = OciavgPref "];
(* Point data: A vs Ohmic(gas ex) avg ci calculated by Parkhurst
   model from Ocui and assuming giascref from state 1, RED *)
ToExpression["OciavgP" <> ToString[Evaluate[State]] <> " = OciavgP "];
(*Point data: A vs  Ohmic (gas ex) avg ci calculated
   by Parkhurst model all current state measurements, PURPLE *)
ToExpression["OavgciPCor" <> ToString[Evaluate[State]] <> " = OavgciPCor "];
(* Point data: A vs Ohmic(gas ex) avg ci calculated by Parkhurst
   model from OcuiCor and  giascref from state 1, MAGENTA *)
ToExpression["OcuiCorP" <> ToString[Evaluate[State]] <> " = OcuiCorP "]; (* Point
 data: A vs Ohmic (gas ex) upper  ci from giasc walking up from clow, Orange *)
ToExpression["OcuiP" <> ToString[Evaluate[State]] <> " = OcuiP "];
(*Point data: A vs  Ohmic (gas ex) upper  ci, BLUE *)
ToExpression["McckMP" <> ToString[Evaluate[State]] <> " = McckMP "];
(*Point data: A vs true mean areole avg ci, GREEN *)
ToExpression["MccAvP" <> ToString[Evaluate[State]] <> " = MccAvP "];
(*Point data: A vs FM Av inverse ci, BLACK *)
ToExpression["p" <> ToString[Evaluate[State]] <> " = p "];
(* Upper pdf distribution gs *)
ToExpression["pd" <> ToString[Evaluate[State]] <> " = pd "];
(* Lower pdf distribution gs *)
ToExpression["pu" <> ToString[Evaluate[State]] <> " = pu "];
(* Upper areole distribution gs *)
ToExpression["pl" <> ToString[Evaluate[State]] <> " = pl "];
(* Lower areole distribution gs *)
ToExpression["pT" <> ToString[Evaluate[State]] <> " = pT "];
(* Total areole distribution added in parallel gs
 for water loss CO2 gain  and not for inert gas transit *)
```

In[12338]:=

```
State = 6;
align = alignlist〚State〛;
(* set alighment to 1 for upper low matched to lower low gs,
or 0 for upper low matched to lower high gs *)
(* number of areoles *)
```

In[12340]:=

```
ToExpression["γu=" <> "Dsu" <> ToString[Evaluate[State]]]
```

Out[12340]=

$$1.32981\, e^{-22.2222\,(-0.85+x)^2} + 6.64904\, e^{-555.556\,(-0.1+x)^2}$$

In[12341]:=

```
ToExpression["γl=" <> "Dsl" <> ToString[Evaluate[State]]]
```

Out[12341]=

$$1.32981\, e^{-22.2222\,(-0.85+x)^2} + 6.64904\, e^{-555.556\,(-0.1+x)^2}$$

#### Find normalization condition: Laisk eq 4 such that y axis is proportion of all stomata/leaf area characterized by that conductance value given by the x axis

In[12342]:=

$$\text{norm} = \text{Re}\left[\int_0^\infty \gamma u \, dx\right]$$

Out[12342]=

0.999785

In[12343]:=

```
γun = γu / norm
```

Out[12343]=

$$1.00021 \left(1.32981\, e^{-22.2222\,(-0.85+x)^2} + 6.64904\, e^{-555.556\,(-0.1+x)^2}\right)$$

In[12344]:=

$$\text{Re}\left[\int_0^\infty \gamma un \, dx\right]$$

Out[12344]=

1.

In[12345]:=

```
p = Plot[γun, {x, 0, xrange}, PlotRange → All, PlotStyle → {clist〚State〛, Thick}]
```

Out[12345]=

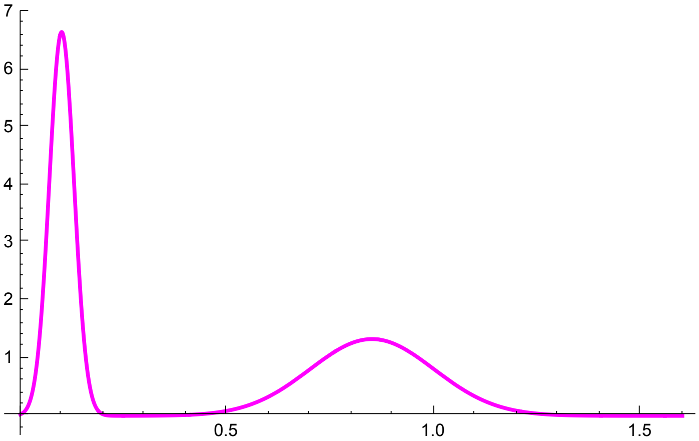


##### What is the mean values of this distribution of conductances?

In[12346]:=

$$\text{gsu} = \text{Re}\left[\int_0^{\infty} \gamma\text{un}\, x \, dx\right]$$

Out[12346]=

```
0.475104
```

#### Total Conductance two sides plus $\gamma$m (inert gas experiment): find apparent gias from inert gas experiment

##### Try to discretize gs; first find the bounding gs values from low to high that describe equal fractions of leaf area

In[12347]:=

```
Clear[y]
```

In[12348]:=

```
gint = Table[0, Anum];
```

In[12349]:=

```
areole = Table[0, Anum];
```

In[12350]:=

$$\text{Do}\Big[\text{sol} = \text{NSolve}\left[\int_0^{y} \gamma\text{un}\, dx == i / \text{Anum},\ y,\ \text{Reals}\right];$$

```
 areole〚i〛 = i / Anum - (i - 1) / Anum;
 y = y /. sol;
 gint〚i〛 = y〚1〛;
 Clear[y], {i, 1, Anum - 1}]
```

In[12351]:=

$$\text{SolL} = \text{NSolve}\left[\int_0^y \gamma\text{un}\, dx == .99999,\ y,\ \text{Reals}\right]$$

Out[12351]=

```
{{y → 1.46613}}
```

In[12352]:=

```
yL = y /. SolL
```

Out[12352]=

```
{1.46613}
```

In[12353]:=

```
gint〚Anum〛 = yL〚1〛
```

Out[12353]=

```
1.46613
```

#### Find the average value of gs for each of these intervals

In[12354]:=

```
gdisc = Table[0, Length[gint]];
```

In[12355]:=

$$\text{gdisc}[\![1]\!] = \text{Re}\left[\int_0^{\text{gint}[\![1]\!]} \gamma\text{un}\ x\, dx\right]$$

Out[12355]=

```
0.000283651
```

In[12356]:=

$$\text{Do}\left[\text{gdisc}[\![i]\!] = \text{Re}\left[\int_{\text{gint}[\![i-1]\!]}^{\text{gint}[\![i]\!]} \gamma\text{un}\ x\, dx\right],\ \{i, 2, \text{Anum}\}\right]$$

#### gdisc are the average conductances for each equal area patch of areole (1/L): sum them up to find the global average (equal weights add to 1)

In[12357]:=

$$\sum_{i=1}^{\text{Anum}} \text{gdisc}[\![i]\!]$$

Out[12357]=

```
0.475089
```

### Lower surface

#### Find normalization condition: Laisk eq 4 such that y axis is proportion of all stomata/leaf area characterized by that conductance value given by the x axis

In[12358]:=

$$\text{norm} = \text{Re}\left[\int_0^{\infty} \gamma l \, dx\right]$$

Out[12358]=

0.999785

In[12359]:=

$$\gamma ln = \gamma l / \text{norm}$$

Out[12359]=

$$1.00021 \left(1.32981 \, e^{-22.2222 \, (-0.85+x)^2} + 6.64904 \, e^{-555.556 \, (-0.1+x)^2}\right)$$

In[12360]:=

$$\text{Re}\left[\int_0^{\infty} \gamma ln \, dx\right]$$

Out[12360]=

1.

In[12361]:=

```
pd = Plot[-γln, {x, 0, xrange}, PlotStyle → {clist〚State〛, Thick}, PlotRange → All]
```

Out[12361]=

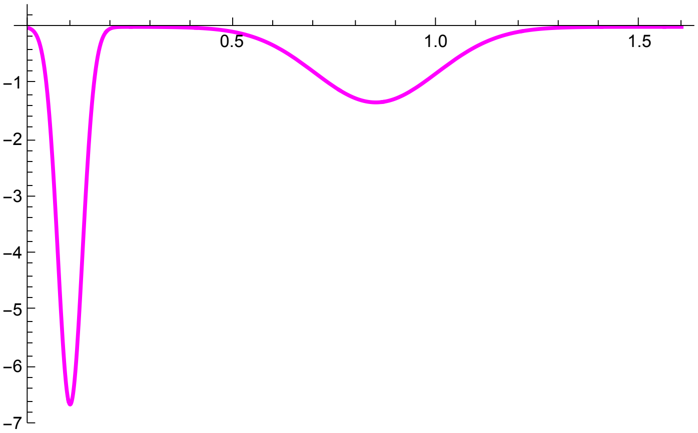


#### What is the mean values of this distribution of conductances?

In[12362]:=

$$\text{gsl} = \text{Re}\left[\int_0^{\infty} \gamma ln \, x \, dx\right]$$

Out[12362]=

0.475104

#### Try to discretize gs; first find the bounding gs values from low to high that describe equal fractions of leaf area

In[12363]:=

```
Clear[y]
```

In[12364]:=

```
gintl = Table[0, Anum];
```

In[12365]:=

```
areole = Table[0, Anum];
```

In[12366]:=

```
Do[sol = NSolve[∫_0^y γln ⅆx == i / Anum, y, Reals];
 areole〚i〛 = i / Anum - (i - 1) / Anum;
 y = y /. sol;
 gintl〚i〛 = y〚1〛;
 Clear[y], {i, 1, Anum - 1}]
```

In[12367]:=

```
SolL = NSolve[∫_0^y γln ⅆx == .99999, y, Reals]
```

Out[12367]=

```
{{y → 1.46613}}
```

In[12368]:=

```
yL = y /. SolL
```

Out[12368]=

```
{1.46613}
```

In[12369]:=

```
gintl〚Anum〛 = yL〚1〛
```

Out[12369]=

```
1.46613
```

#### Find the average value of gs for each of these intervals

In[12370]:=

```
gdiscL = Table[0, Length[gint]];
```

In[12371]:=

```
gdiscl = Table[0, Length[gint]];
```

In[12372]:=

```
gdiscL〚1〛 = Re[∫_0^(gintl〚1〛) γln x ⅆx]
```

Out[12372]=

```
0.000283651
```

In[12373]:=

```
Do[gdiscL〚i〛 = Re[∫_(gintl〚i-1〛)^(gintl〚i〛) γln x ⅆx], {i, 2, Anum}]
```

gdisc are the average conductances for each equal area patch of areole (1/L): sum them up to find the global average (equal weights add to 1)

In[12374]:=

$$\sum_{i=1}^{\text{Anum}} \text{gdiscL}[\![i]\!]$$

Out[12374]=

```
0.475089
```

Both gdisc gdiscL run low to high: To invert gdiscl for unaligned, or preserve order for aligned

In[12375]:=

```
If[align ≠ 1, Do[gdiscl〚i + 1〛 = gdiscL〚Anum - i〛, {i, 0, Anum - 1}], gdiscl = gdiscL];
```

Find $\gamma$ta, the total true conductance of each areole as seen by an inert gas transiting across leaf

In[12376]:=

```
γta = Table[0, Anum];
```

In[12377]:=

$$\text{Do}\left[\gamma\text{ta}[\![i]\!] = \frac{1}{\frac{1}{\text{gdisc}[\![i]\!]} + \frac{\text{Anum}}{\gamma\text{m}} + \frac{1}{\text{gdiscl}[\![i]\!]}}, \{i, 1, \text{Anum}\}\right]$$

Sum total conductances of each areole in parallel across leaf to find total leaf conductance as for inert gas,
and also sum the stomatal (surface) conductances of each areole for each surface, and then use these to find the conventional Ohmic definition of whole leaf gm [1/gm=1/gt-1/gsu-1/gsl], gmd (as opposed to the true value, $\gamma$m):

In[12378]:=

$$\gamma\text{td} = \sum_{i=1}^{\text{Anum}} \gamma\text{ta}[\![i]\!] ;$$

In[12379]:=

$$\text{gsu} = \sum_{i=1}^{\text{Anum}} \text{gdisc}[\![i]\!] ;$$

In[12380]:=

$$\text{gsl} = \sum_{i=1}^{\text{Anum}} \text{gdiscl}[\![i]\!] ;$$

In[12381]:=

```
gst = 1 / (1 / gsu + 1 / gsl);
```

In[12382]:=

$$\text{gmd} = \frac{1}{\frac{1}{\gamma\text{td}} - \frac{1}{\text{gsu}} - \frac{1}{\text{gsl}}};$$

##### Plot areole by areole conductances: upper, lower total (in parallel for CO2 uptake, not inert gas transport)

In[12383]:=

```
pu = ListPlot[Anum * gdisc, PlotStyle → clist〚State〛];
```

In[12384]:=

```
pl = ListPlot[Anum * gdiscl, PlotStyle → clist〚State〛];
```

In[12385]:=

```
gdiscT = Table[0, Anum];
```

In[12386]:=

```
Do[gdiscT〚i〛 = Anum (gdisc〚i〛 + gdiscl〚i〛), {i, 1, Anum}]
```

In[12387]:=

```
pT = ListPlot[gdiscT, PlotStyle → clist〚State〛];
```

##### Describe normalized dispersion of areole conductances around mean for each surface

In[12388]:=

```
sqergsu = Table[0, Anum];
sqergsl = Table[0, Anum];
```

In[12390]:=

```
Do[sqergsu〚i〛 = (Anum gdisc〚i〛 - gsu)^2, {i, 1, Anum}]
```

In[12391]:=

```
Do[sqergsl〚i〛 = (Anum gdiscl〚i〛 - gsl)^2, {i, 1, Anum}]
```

In[12392]:=

```
RMSEU = Sqrt[Total[sqergsu] / Anum];
```

In[12393]:=

```
RMSEL = Sqrt[Total[sqergsl] / Anum];
```

In[12394]:=

```
NRMSEU = RMSEU / gsu;
NRMSEL = RMSEL / gsl;
```

---

#### Calculations of areole by areole A for Wong exp with net A from lower cuvette zero

##### As vcmax is scaled to whole leaf, need to solve each areole as if it were a whole leaf: gs is re-normalized to whole leaf by Anum, and when totaling Ak to find gas exchange observed value (whole leaf) divide total by Anum.

Two ways to solve:
1. For Wong exp, simultaneously fit co2 in lower cuvette ‘cl’ and all Ak subject to constraint that sum of all lower co2 fluxes “Alow’ is zero. Ak is areole assimilation, Alow and Ahigh are the co2 fluxes across lower and upper areole surfaces.
2. For cuvette with lower cl known.

#### Declare variables

In[12396]:=

```
Ak = Table[Symbol["A" <> ToString[i]], {i, Anum}];
```

In[12397]:=

```
Avk = Table[0, Length[Anum]];
```

In[12398]:=

```
solk = Table[0, Anum];
ciUk = Table[0, Anum];
ciLk = Table[0, Anum];
AUk = Table[0, Anum];
ALk = Table[0, Anum];
At = Table[Atot, Length[Ak]];
Aktot = Table[0, Anum];
lowA = Table[0, Anum];
highA = Table[0, Anum];
avgc = Table[0, Anum];
cck = Table[0, Anum];
fc = Table[0, Anum];
sol = Table[0, Length[calist]]
```

Out[12410]=

```
{0, 0, 0, 0, 0, 0, 0, 0, 0}
```

Create a table of areole solutions to be solved for individual Aks and cl given stomatal distributions and cu.

In[12411]:=

```
Do[fc〚i〛 = c[Anum gdisc〚i〛, Anum gdiscl〚i〛, Ak〚i〛], {i, 1, Anum}]
(* At this point Ak is a list of variables A1,A2...A100 *)
```

In[12412]:=

```
fc;
```

Find expressions from avg ci for cc,k to feed into Farquhar model to find areole specific A (Ak)

In[12413]:=

$$\text{avgc} = \frac{1}{L} \int_0^L \text{fc} \, dz;$$

In[12414]:=

```
cck = avgc - Ak / gm;
```

#### Find expressions for fluxes of CO2 from each areole as functions of Ak and cl

In[12415]:=

$$\text{lowA} = -\frac{\phi\ \text{cD}}{1.6\ \tau}\ \partial_z\ \text{fc}\ /.\ \ z \to L;$$

In[12416]:=

$$\text{highA} = -\frac{\phi\ \text{cD}}{1.6\ \tau}\ \partial_z\ \text{fc}\ /.\ \ z \to 0;$$

#### Find expressions for Farquhar model A for each areole Avk from avg ci expressions as functions of Ak and cl and start equation list with constraint all lower fluxes sum to zero

In[12417]:=

```
Avk = Av /. cc → cck;
```

In[12418]:=

```
Ajk = Aj /. cc → cck;
```

In[12419]:=

```
EQlist = Table[0, Anum + 1];
```

In[12420]:=

```
EQlist〚1〛 = Total[lowA] == 0;
```

In[12421]:=

```
EQlist;
```

#### Add equalities between Farquhar model total assimilation per areole ‘Avk’ and total flux across upper and lower surfaces ‘highA-lowA’ (note sign convention: lower out is positive)

In[12422]:=

```
Do[ EQlist〚i + 1〛 = Min[Avk〚i〛, Ajk〚i〛] == highA〚i〛 - lowA〚i〛, {i, 1, Anum}]
seeds = Table[0, Anum + 1];
```

In[12424]:=

```
seeds〚1〛 = Transpose[{cl, cu}];
```

In[12425]:=

```
Aseed = Transpose[{Ak, At}];
```

In[12426]:=

```
Do[seeds〚i + 1〛 = Aseed〚i〛, {i, 1, Anum}];
```

#### Find solution to system for areole specific Ak and cl by equating all lower fluxes to zero<br>Loop through all ca values for A/ci curve, setting cu to ca and then solving system

#### and building table of solutions for each ca.

In[12427]:=

```
seeds;
```

In[12428]:=

```
Do[ca = calist⟦j⟧;
 EQlistcu = EQlist /. cu → calist⟦j⟧;
 seedscu = seeds /. cu → calist⟦j⟧;
 sol⟦j⟧ = FindRoot[EQlistcu, seedscu, MaxIterations → 200], {j, 1, Length[calist]}]
```

#### Pull out particular solutions at ca=400 ‘calist[[8]]’ for all areole assimilation rates ‘Ak’ and and all areole ci gradients ‘fc.’

In[12429]:=

```
Aksol = Ak /. sol⟦8⟧ /. cu → calist⟦8⟧;
```

In[12430]:=

```
fcsol = fc /. sol⟦8⟧ /. cu → calist⟦8⟧;
```

#### Find upper and lower ci cl

In[12431]:=

```
ciUk = fcsol /. z → 0 /. cu → calist⟦8⟧;
```

In[12432]:=

```
ciLk = fcsol /. z → L /. cu → calist⟦8⟧;
```

In[12433]:=

```
clow = cl /. sol⟦8⟧ /. cu → calist⟦8⟧;
```

In[12434]:=

```
dcik = (ciUk - ciLk); (* dci for each areole *)
```

#### Find areole scale fluxes (pos is inward: sum for each leaf surface and add for total A) from cu=400 sol

In[12435]:=

```
Do[AUk⟦i⟧ = gdisc⟦i⟧/1.6 (cu - ciUk⟦i⟧), {i, 1, Anum}]
```

In[12436]:=

```
Do[ALk⟦i⟧ = gdiscl⟦i⟧/1.6 (clow - ciLk⟦i⟧), {i, 1, Anum}]
```

In[12437]:=

```
Do[Aktot⟦i⟧ = AUk⟦i⟧ + ALk⟦i⟧ /. cu → calist⟦8⟧, {i, 1, Anum}]
```

#### Check solution conserves CO2

##### Find average ci and cc in each individual areole

In[12438]:=

```
cikM = avgc /. sol〚8〛 /. cu → calist〚8〛;
cckM = cikM - Aksol / gm;
```

In[12440]:=

```
AvjkMcc = Table[0, Length[cckM]]
```

Out[12440]=

```
{0, 0, 0, 0, 0, 0, 0, 0, 0, 0, 0, 0, 0, 0, 0, 0, 0, 0, 0, 0, 0, 0, 0, 0,
 0, 0, 0, 0, 0, 0, 0, 0, 0, 0, 0, 0, 0, 0, 0, 0, 0, 0, 0, 0, 0, 0, 0, 0, 0,
 0, 0, 0, 0, 0, 0, 0, 0, 0, 0, 0, 0, 0, 0, 0, 0, 0, 0, 0, 0, 0, 0, 0, 0, 0,
 0, 0, 0, 0, 0, 0, 0, 0, 0, 0, 0, 0, 0, 0, 0, 0, 0, 0, 0, 0, 0, 0, 0, 0, 0, 0}
```

##### Find A for each areole based on avg cc and Av Farquhar model (should match Ak as used avg cc to drive areole model)

In[12441]:=

```
Do[AvjkMcc〚i〛 = 10^6 Min[Av, Aj] /. cc → cckM [[i]], {i, 1, Length[cckM]}]
(* areole scale Farquhar model *)
```

##### Find totals at leaf level for different representations of total A

In[12442]:=

```
10^6 Total[Aksol] / Anum (* Areole  solutions for Ak *)
```

Out[12442]=

```
19.5766
```

In[12443]:=

```
10^6 Total[Aktot] (* Sum upper and lower CO2 fluxes for each areole *)
```

Out[12443]=

```
19.5766
```

In[12444]:=

```
Total[AvjkMcc] / Anum
 (* Areole scale Farquahr model mean, should be exactly Aktot *)
```

Out[12444]=

```
19.5766
```

In[12445]:=

```
10^6 Av /. cc → Total[cckM] / Anum
   (* Farquhar model inverted at leaf scale based on average areole mean ci *)
```

Out[12445]=

```
22.16
```

##### Check upper and lower individual areole fluxes of CO2: ‘LFA’ is total absolute

##### fluxes from lower surface as index of how out of EQ ind areoles are.

In[12446]:=

```
AUksol = Table[0, Anum];
ALksol = Table[0, Anum];
Do[AUksol[[i]] = gdisc[[i]]/1.6 (cu - ciUk[[i]]) /. cu → calist[[8]], {i, 1, Anum}];
Do[ALksol[[i]] = gdiscl[[i]]/1.6 (clow - ciLk[[i]]), {i, 1, Anum}];
AUksol 10^6 Anum;
ALksol 10^6 Anum;
(AUksol + ALksol) 10^6 Anum;
Total[ALksol] (* Expected value zero *)
LFA = Total[Abs[ALksol]] 10^6
```

Out[12453]=

$-1.27055 \times 10^{-21}$

Out[12454]=

5.88378

In[12455]:=

```
LFAErr = 100 LFA / (Total[(AUksol + ALksol)] 10^6 )
```

Out[12455]=

30.0552

---

#### Find Ohmic Equivalent terms as observed by gas exchange

In[12456]:=

```
AkGT = Total[Aktot];
(* Gas ex measures total CO2 flux into leaf: for some experiments lower
   is net zero aso thia represents total CO2 into upper surface *)
```

##### Ohmic model ci,u based on observed upper surface gx (AkGT, gsu)

In[12457]:=

```
Ocui = cu - 1.6 AkGT / gsu /. cu → calist[[8]]
```

Out[12457]=

0.00033407

##### Ohmic ci,l based on zero lower net flux

In[12458]:=

```
Ocli = clow ;(* Ohmic lower ci*)
```

##### Delta ci from Ohmic models

In[12459]:=

```
Odci = Ocui - Ocli; (*Ohmic delta ci through leaf*)
```

#### Find Ohmic gias in water units from Parkhurst model of ci with uptake from one surface

In[12460]:=

```
ORiasc = 2 Odci / AkGT (* Ohmic IAS Res to co2 based on Parkhurst idea that for
    homogeneous uptake through thickness avg co2 mol travels half distance *)
```

Out[12460]=

```
1.04775
```

In[12461]:=

```
Ogiasc = 1 / ORiasc (* compare to giasc *)
```

Out[12461]=

```
0.954425
```

In[12462]:=

```
ORias = ORiasc / 1.6 (* Ohmic IAS Res to H2O*)
```

Out[12462]=

```
0.654845
```

In[12463]:=

```
Ogias = 1 / ORias (* Ohmic gias for water, compare to gias *)
```

Out[12463]=

```
1.52708
```

In[12464]:=

```
Oavgci = Ocui - AkGT / (3 Ogiasc)
```

Out[12464]=

```
0.000327233
```

#### Ohmic average ci and cui computed using ‘true’ reference giasc

#### State 1 only: Set giascref value to current giasc

In[12465]:=

```
OgiascRef = If[State == 1, Ogiasc, OgiascRef] (* Set ref value for remaining sims *)
```

Out[12465]=

```
1.48689
```

In[12466]:=

```
OcuiCor = clow + AkGT / (2 OgiascRef)
   (* Ohmic upper ci 'corrected' for unsat with reference state Ogiasc *)
```

Out[12466]=

```
0.000330397
```

In[12467]:=

```
OavgciRef = Ocui - AkGT / (3 OgiascRef)
   (* Ohmic avg ci using a giascref measured in first state and assumed
     constant - but if mde this correction would also correct cui, as below *)
```

Out[12467]=

```
0.000329681
```

In[12468]:=

```
OavgciCor = OcuiCor - AkGT / (3 OgiascRef)
   (* Ohmic avg ci 'corrected' for unsat with reference state giasc *)
```

Out[12468]=

```
0.000326009
```

#### Areole (true) ci measures and aggregates (mean across areoles ))

In[12469]:=

```
ciukM = Total[ciUk] / Anum;
```

In[12470]:=

```
cilkM = Total[ciLk] / Anum;
```

In[12471]:=

```
McckM = Total[cckM] / Anum ;(* mean of cc's across areoles *)
```

In[12472]:=

```
McikM = Total[cikM] / Anum; (* mean of average ci's across areoles *)
```

In[12473]:=

```
dcikM = Total[dcik] / Anum; (* average dci across all areoles *)
```

In[12474]:=

```
Mgmk = AkGT / (McikM - McckM)
```

Out[12474]=

```
0.2
```

In[12475]:=

```
Mgiasck = AkGT / (3 (ciukM - McikM))
```

Out[12475]=

```
1.57031
```

In[12476]:=

```
MgmkErr = (gm - Mgmk) / gm;
MgiasckErr = (giasc - Mgiasck) / giasc;
```

##### Inverse modeling of Ohmic avg ci, ciu, cc from true FM fed A averaged across leaf surface and true gm, giasc compared to areole mean quantities:
##### Expected to hold for all sims (Check) as products of areole specific properties with constants (gm, giasc) should be well-behaved.

In[12478]:=

```
MccAvj = cc /. FindRoot[AkGT == Min[Av, Aj], {cc, McckM}]
```

Out[12478]=

```
0.000171069
```

In[12479]:=

```
MciAvj = MccAvj + AkGT / gm
```

Out[12479]=

```
0.000268952
```

In[12480]:=

```
MciAVJErr = 100 (McikM - MciAvj) / McikM
```

Out[12480]=

```
4.0023
```

In[12481]:=

```
MciuAvj = MciAvj + AkGT / (3 giasc)
```

Out[12481]=

```
0.000273107
```

In[12482]:=

```
MciuAvjErr = 100 (ciukM - MciuAvj) / ciukM
```

Out[12482]=

```
3.94381
```

#### Ohmic gm inference based on current observed gias,c AkGT and inverted FM to get Ohmic cc (MccAv)

In[12483]:=

```
Ogm = AkGT / (Oavgci - MccAvj) (* Allows giasc to change in reponse to info about
   dci from zero net lower flux and so absorb error: expect compensates *)
```

Out[12483]=

```
0.125359
```

#### Ohmic gm from Ocui and gias,c corrected back to ref state

In[12484]:=

```
OgmRef = AkGT / (OavgciRef - MccAvj) (* using ref state from
   first run should lead to large errors as distribution changes *)
```

Out[12484]=

```
0.123424
```

#### Ohmic gm from cui walked up from cL and gias,c corrected back to ref state

In[12485]:=

```
OgmCor = AkGT / (OavgciCor - MccAvj)
```

Out[12485]=

```
0.12635
```

#### Ohmic errors relative to true areole means: This comparison is valid if areole means behave well above

In[12486]:=

```
ciAvgRefErr = 100 (MciAvj - OavgciRef) / MciAvj
   (* Percent error of average ci walked down from Ociu and ref giasc *)
```

Out[12486]=

```
-22.5801
```

In[12487]:=

```
ciAvgCorErr = 100 (MciAvj - OavgciCor) / MciAvj
   (* Percent error of average ci walked down from OciuCor and ref giasc *)
```

Out[12487]=

```
-21.2146
```

In[12488]:=

```
ciUErr = 100 (ciukM - Ocui) / ciukM
   (* Percent error of upper ci calculated gas ex vs true areole mean value *)
```

Out[12488]=

```
-17.4978
```

In[12489]:=

```
ciLErr = 100 (cilkM - Ocli) / cilkM
```

Out[12489]=

```
-16.4436
```

In[12490]:=

```
ciUCorErr =
 100 (ciukM - OcuiCor) / ciukM (* Error in ciu walked up from clow with giascref *)
```

Out[12490]=

```
-16.206
```

In[12491]:=

```
gsuErr = 100 (gsu - (1.6 AkGT / (cu - MciuAvj))) / gsu /.
  cu → calist〚8〛 (* Percent error in gsu relative to value that gives correct
    Fm expected value in OHmic calculation: gsu is true average for surface,
   but as it is variable at areole level and A is too so the ratio of the
    averages misbehaves. Suppressing as not sure makes sense to show? *)
```

Out[12491]=

```
48.0428
```

In[12492]:=

```
gsuCorErr =
 100 (gsu - (1.6 AkGT / (cu - OcuiCor))) / gsu /. cu → calist〚8〛 (*error in inferenece
    of gsu based on correcting from lower surface with ref giasc *)
```

Out[12492]=

```
5.2766
```

In[12493]:=

```
NOdci = Odci / dcikM (* cui-clow relative to true mean areole dci *)
```

Out[12493]=

```
1.6453
```

In[12494]:=

```
OgmErr = 100 (gm - Ogm) / gm
```

Out[12494]=

```
37.3204
```

In[12495]:=

```
OgmRefErr = 100 (gm - OgmRef) / gm
```

Out[12495]=

```
38.288
```

In[12496]:=

```
OgmCorErr = 100 (gm - OgmCor) / gm
```

Out[12496]=

```
36.8252
```

In[12497]:=

```
OgiascErr = 100 (giasc - Ogiasc) / giasc;
```

#### Plot A/ci results

In[12498]:=

```
fmcc = 10^-6 Table[10 i, {i, 1, 40}];
```

In[12499]:=

```
fmA = Table[0, Length[fmcc]];
```

In[12500]:=

```
Length[fmA]
```

Out[12500]=

```
40
```

In[12501]:=

```
Length
```

Out[12501]=

```
Length
```

In[12502]:=

```
Do[fmA〚i〛 = Min[Av, Aj] /. cc → fmcc〚i〛, {i, 1, Length[fmcc]}]
```

In[12503]:=

```
N[fmA]
```

Out[12503]=

{-0.0000125, $-7.5 \times 10^{-6}$, $-3.40909 \times 10^{-6}$, 0., $1.96162 \times 10^{-6}$, $3.84776 \times 10^{-6}$, $5.66269 \times 10^{-6}$, $7.41038 \times 10^{-6}$, $9.09449 \times 10^{-6}$, 0.0000107184, 0.0000122854, 0.0000137983, 0.0000152598, 0.0000166727, 0.0000179348, 0.00001875, 0.0000195, 0.0000201923, 0.0000208333, 0.0000214286, 0.0000219828, 0.0000225, 0.0000229839, 0.0000234375, 0.0000238636, 0.0000242647, 0.0000246429, 0.000025, 0.0000253378, 0.0000256579, 0.0000259615, 0.00002625, 0.0000265244, 0.0000267857, 0.0000270349, 0.0000272727, 0.0000275, 0.0000277174, 0.0000279255, 0.000028125}

In[12504]:=

```
fmAcc = Transpose[{fmcc, fmA}];
fmAccP = ListPlot[fmAcc, PlotStyle → Black, Joined → True]
 (* True Farquhar model A/ci relation at areole scale *)
```

Out[12505]=

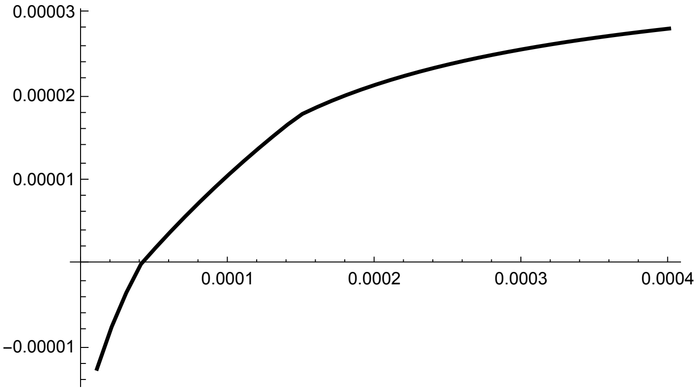


In[12506]:=

```
OciavgP = ListPlot[{{Oavgci, AkGT}}, PlotStyle → Purple]; (* find avg ci
 from PM and walking down from ciu using giasc from current state *)
```

In[12507]:=

```
OciavgPref = ListPlot[{{OavgciRef, AkGT}}, PlotStyle → Red];
(* find avg ci from PM and walking down from ciu using
 a giascref from ref state and assuming does not change. *)
```

In[12508]:=

```
OavgciPCor = ListPlot[{{OavgciCor, AkGT}}, PlotStyle → Magenta];
```

In[12509]:=

```
OcuiCorP = ListPlot[{{OcuiCor, AkGT}}, PlotStyle → Orange];
(* find ciu from PM and walking up from cil using giasc,ref from ref state. *)
```

In[12510]:=

```
OcuiP = ListPlot[{{Ocui, AkGT}}, PlotStyle → Blue]; (* gas x cui *)
```

In[12511]:=

```
McckMP = ListPlot[{{McckM, AkGT}}, PlotStyle → Green];
(* Measured A vs actual mean areole average ci*)
```

In[12512]:=

```
MccAvP = ListPlot[{{MccAv, AkGT}}, PlotStyle → Black];
(* Measured A vs FM Av inverse ci*)
```

In[12513]:=

```
Show[MccAvP, McckMP]
```

Out[12513]=

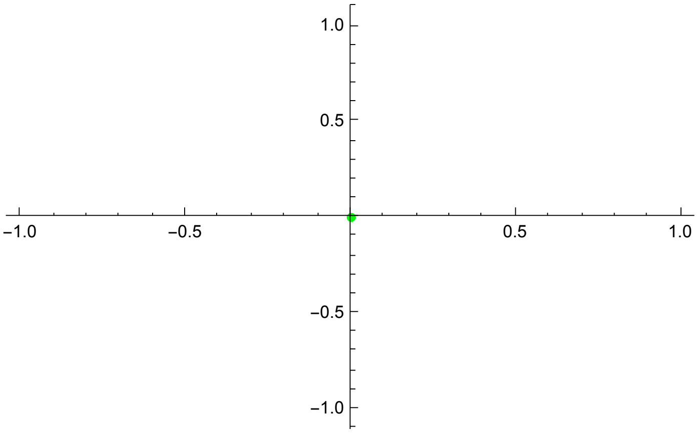


In[12514]:=

```
Show[fmAccP, OciavgP, OciavgPref, OcuiCorP, OcuiP, OavgciPCor, MccAvP]
```

Out[12514]=

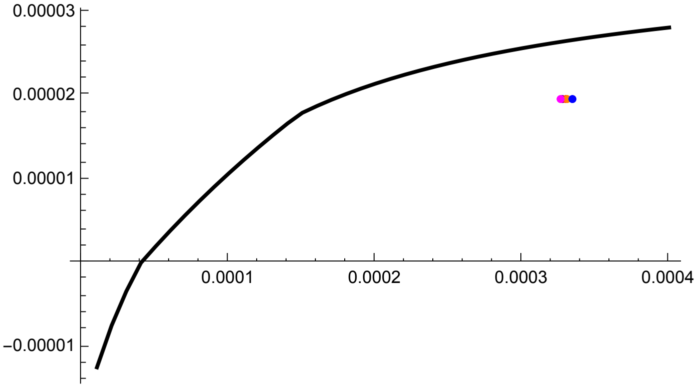


#### Scaled A/ci curves at areole scale: ‘acik’ is areole avg ci and A from solution so should follow FM; aciUk is ciU vs sum of upper and lower fluxes (should be equal to Aksol) but will show deviation from FM to extent lower fluxes non-zero.

In[12515]:=

```
Acik = Transpose[{10^6 cikM, 10^6 Aksol}];
AciUk = Transpose[{10^6 ciUk, 10^6 Anum Aktot}];
AUciUk = Transpose[{10^6 ciUk, 10^6 Anum AUksol}];
```

In[12518]:=

```
AcikP = ListPlot[Acik, PlotStyle → {Red, Thick}];
```

In[12519]:=

```
AciUkP = ListPlot[AciUk, PlotStyle → {Blue, Thick}];
```

In[12520]:=

```
AUciUkP = ListPlot[AUciUk, PlotStyle → {Magenta, Thick}];
```

In[12521]:=

```
scfmAci = Transpose[{10^6 fmcc, 10^6 fmA}];
scfmAciP = ListPlot[scfmAci, PlotStyle → {Black, Thick}, Joined → True];
(* True Farquhar model A/ci relation at areole scale *)
```

In[12523]:=

```
scOciavgPref = ListPlot[{{10^6 OavgciRef, 10^6 AkGT}},
   PlotStyle → Red, PlotMarkers → "OpenMarkers"]; (* find avg ci
 from PM and walking down from ciu using a giasc from ref state  *)
```

In[12524]:=

```
scOcuiP = ListPlot[{{10^6 Ocui, 10^6 AkGT}},
   PlotStyle → Blue, PlotMarkers → "OpenMarkers"]; (* gas x cui *)
```

In[12525]:=

```
Show[scfmAciP, AUciUkP, AciUkP, AcikP, scOcuiP,
 scOciavgPref, PlotRange → All, AxesOrigin → {0, 0},
 AxesStyle → Directive[Black, 28], ImageSize → 600, AspectRatio → 1]
```

Out[12525]=

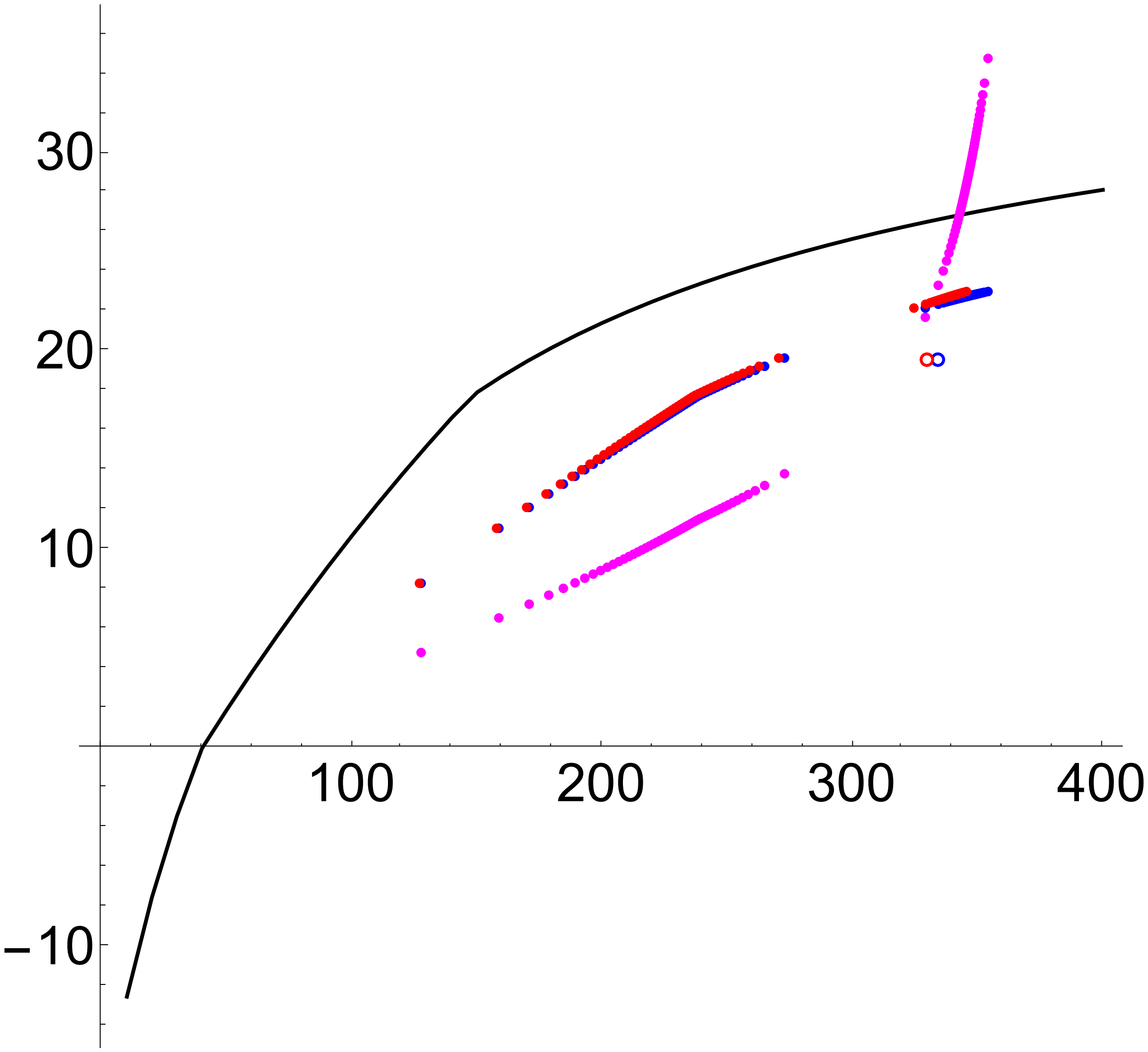

#### Build A Oci_avg curve from all solutions

In[12526]:=

```
sol〚1〛;
```

In[12527]:=

```
AllOcui = Table[0, Length[calist]];
AllOavgci = Table[0, Length[calist]];
AllAkGT = Table[0, Length[calist]];
```

In[12530]:=

```
Do[ca = calist〚j〛;
 Aksol = Ak /. sol〚j〛 /. cu → calist〚j〛;
 fcsol = fc /. sol〚j〛 /. cu → calist〚j〛;
 ciUk = fcsol /. z → 0 /. cu → calist〚j〛;
 ciLk = fcsol /. z → L /. cu → calist〚j〛;
 clow = cl /. sol〚j〛 /. cu → calist〚j〛;
 AkGT = Total[Aksol] / Anum;
 Ocui = cu - 1.6 AkGT / gsu (* Ohmic upper ci*) /. cu → calist〚j〛;
 Oavgci = Ocui - AkGT / (3 Ogiasc);
 AllOcui〚j〛 = Ocui;
 AllOavgci〚j〛 = Oavgci;
 AllAkGT〚j〛 = AkGT;
 OAciu = Transpose[{AllOcui, AllAkGT}];
 OAciavg = Transpose[{AllOavgci, AllAkGT}], {j, 1, Length[calist]}]
```

In[12531]:=

```
OAciavgP = ListPlot[OAciavg, PlotStyle → Red, Joined → True];
(* State 1 ref curve avg ci PM model and gasx cui *)
OAciuP = ListPlot[OAciu, PlotStyle → Blue, Joined → True];
(* State 1 ref curve gasx cui *)
```

#### Black line is Farquhar model and areole scale true relation, Red is gas ex A/ci based on Ohmic ci_avg using Ogiasc, Blue is Ohmic A/ciu.

In[12533]:=

```
Show[OAciuP, fmAccP, OAciavgP, PlotRange → All]
```

Out[12533]=

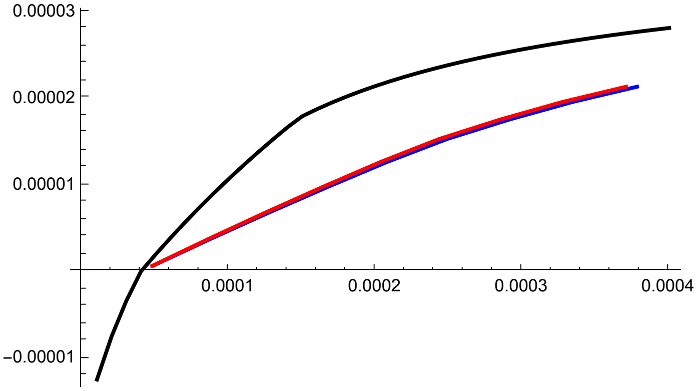


In[12534]:=

```
Egs = gsu;
```

#### Accumulate Plots: avgciAciP and ciAciP are state 1 ref curves

In[12535]:=

```
ToExpression["OAciavgP" <> ToString[Evaluate[State]] <> " = OAciavgP "];
(* Aci curve from state of choice RED *)
ToExpression["OAciuP" <> ToString[Evaluate[State]] <> " = OAciuP "];
(* Aciu curve from state of choice BLUE *)
ToExpression["fmAccP" <> ToString[Evaluate[State]] <> " = fmAccP "];
(* Aci curve Farquhar model for kth areole ci, BLACK *)
ToExpression["OciavgPref" <> ToString[Evaluate[State]] <> " = OciavgPref "];
(* Point data: A vs Ohmic(gas ex) avg ci calculated by Parkhurst
   model from Ocui and assuming giascref from state 1, RED *)
ToExpression["OciavgP" <> ToString[Evaluate[State]] <> " = OciavgP "];
(*Point data: A vs  Ohmic (gas ex) avg ci calculated
   by Parkhurst model all current state measurements, PURPLE *)
ToExpression["OavgciPCor" <> ToString[Evaluate[State]] <> " = OavgciPCor "];
(* Point data: A vs Ohmic(gas ex) avg ci calculated by Parkhurst
   model from OcuiCor and  giascref from state 1, MAGENTA *)
ToExpression["OcuiCorP" <> ToString[Evaluate[State]] <> " = OcuiCorP "]; (* Point
 data: A vs Ohmic (gas ex) upper  ci from giasc walking up from clow, Orange *)
ToExpression["OcuiP" <> ToString[Evaluate[State]] <> " = OcuiP "];
(*Point data: A vs  Ohmic (gas ex) upper  ci, BLUE *)
ToExpression["McckMP" <> ToString[Evaluate[State]] <> " = McckMP "];
(*Point data: A vs true mean areole avg ci, GREEN *)
ToExpression["MccAvP" <> ToString[Evaluate[State]] <> " = MccAvP "];
(*Point data: A vs FM Av inverse ci, BLACK *)
ToExpression["p" <> ToString[Evaluate[State]] <> " = p "];
(* Upper pdf distribution gs *)
ToExpression["pd" <> ToString[Evaluate[State]] <> " = pd "];
(* Lower pdf distribution gs *)
ToExpression["pu" <> ToString[Evaluate[State]] <> " = pu "];
(* Upper areole distribution gs *)
ToExpression["pl" <> ToString[Evaluate[State]] <> " = pl "];
(* Lower areole distribution gs *)
ToExpression["pT" <> ToString[Evaluate[State]] <> " = pT "];
(* Total areole distribution added in parallel gs
 for water loss CO2 gain  and not for inert gas transit *)
```

#### Accumulate Data

In[12550]:=

```
ToExpression["gmd" <> ToString[Evaluate[State]] <> " = gmd "];
ToExpression["ɤtd" <> ToString[Evaluate[State]] <> " = ɤtd "];
ToExpression["Ogias" <> ToString[Evaluate[State]] <> " = Ogias "];
ToExpression["Ogiasc" <> ToString[Evaluate[State]] <> " = Ogiasc "];
ToExpression["OgiascErr" <> ToString[Evaluate[State]] <> " = OgiascErr "];
ToExpression["Odci" <> ToString[Evaluate[State]] <> " = Odci "];
ToExpression["gst" <> ToString[Evaluate[State]] <> " = gst "];
ToExpression["AkGT" <> ToString[Evaluate[State]] <> " = AkGT "];
ToExpression["Egs" <> ToString[Evaluate[State]] <> " = Egs "];
ToExpression["LFA" <> ToString[Evaluate[State]] <> " = LFA "];
ToExpression["LFAErr" <> ToString[Evaluate[State]] <> " = LFAErr "];
ToExpression["ciAvgRefErr" <> ToString[Evaluate[State]] <> " = ciAvgRefErr "];
ToExpression["ciAvgCorErr" <> ToString[Evaluate[State]] <> " = ciAvgCorErr "];
ToExpression["ciUErr" <> ToString[Evaluate[State]] <> " = ciUErr "];
ToExpression["ciLErr" <> ToString[Evaluate[State]] <> " = ciLErr "];
ToExpression["ciUCorErr" <> ToString[Evaluate[State]] <> " = ciUCorErr "];
ToExpression["gsuErr" <> ToString[Evaluate[State]] <> " = gsuErr "];
ToExpression["gsuCorErr" <> ToString[Evaluate[State]] <> " = gsuCorErr "];
ToExpression["NRMSEU" <> ToString[Evaluate[State]] <> " = NRMSEU "];
ToExpression["NRMSEL" <> ToString[Evaluate[State]] <> " = NRMSEL "];
ToExpression["RMSEU" <> ToString[Evaluate[State]] <> " = RMSEU "];
ToExpression["RMSEL" <> ToString[Evaluate[State]] <> " = RMSEL "];
ToExpression["NOdci" <> ToString[Evaluate[State]] <> " = NOdci "];
ToExpression["OgmErr" <> ToString[Evaluate[State]] <> " = OgmErr "];
ToExpression["OgmRefErr" <> ToString[Evaluate[State]] <> " = OgmRefErr "];
ToExpression["OgmCorErr" <> ToString[Evaluate[State]] <> " = OgmCorErr"];
ToExpression["MgmkErr" <> ToString[Evaluate[State]] <> " = MgmkErr "];
ToExpression["MgiasckErr" <> ToString[Evaluate[State]] <> " = MgiasckErr"];
```

### Results

In[12578]:=

```
gmt = {gmd1, gmd2, gmd3, gmd4, gmd5, gmd6} (* ohmic gias as ob in gasx =
  true total from inert gas exp - true avg upper and lower gs added in series *)
```

Out[12578]=

```
{2.37903, 2.33352, 2.21633, 2.05679, 1.81902, 1.52708}
```

In[12579]:=

```
Ogiast = {Ogias1, Ogias2, Ogias3, Ogias4, Ogias5, Ogias6}
 (* Ohmic estimates of gias from est ciu, cil assuming saturation *)
```

Out[12579]=

```
{2.37903, 2.33352, 2.21633, 2.05679, 1.81902, 1.52708}
```

In[12580]:=

```
Ogiasct = {Ogiasc1, Ogiasc2, Ogiasc3, Ogiasc4, Ogiasc5, Ogiasc6}
 (* Ohmic estimates of gias from est ciu, cil assuming saturation *)
```

Out[12580]=

```
{1.48689, 1.45845, 1.3852, 1.28549, 1.13689, 0.954425}
```

In[12581]:=

```
γtt = {γtd1, γtd2, γtd3, γtd4, γtd5, γtd6}
 (* total g for inert gas across leaf water units *)
```

Out[12581]=

```
{0.266409, 0.256012, 0.245092, 0.232931, 0.21979, 0.205567}
```

In[12582]:=

```
gstt = {gst1, gst2, gst3, gst4, gst5, gst6} (* total g for surfaces
  added in series as for calculating gmd from γtd seen by inert gas *)
```

Out[12582]=

```
{0.300004, 0.287561, 0.275566, 0.26268, 0.249997, 0.237544}
```

In[12583]:=

```
Odcit = {Odci1, Odci2, Odci3, Odci4, Odci5, Odci6}
 (* Ohmic ci from gas exchange with saturation and cil=cl *)
```

Out[12583]=

$\{7.56797 \times 10^{-6}, 7.66647 \times 10^{-6}, 7.97308 \times 10^{-6}, 8.4788 \times 10^{-6}, 9.35587 \times 10^{-6}, 0.0000102557\}$

In[12584]:=

```
AkGTt = {AkGT1, AkGT2, AkGT3, AkGT4, AkGT5, AkGT6}
 (* Total of all areole k photosynthesis from FM(mean ci of kth areole)*)
```

Out[12584]=

```
{0.0000241452, 0.0000240139, 0.000023757, 0.0000234883, 0.0000229951, 0.0000213389}
```

In[12585]:=

```
Egst = {Egs1, Egs2, Egs3, Egs4, Egs5, Egs6}
 (* gsu for E in upper cuvette, used to predict ciu from A, cu *)
```

Out[12585]=

```
{0.600007, 0.575121, 0.551131, 0.52536, 0.499994, 0.475089}
```

In[12586]:=

```
LFAt = {LFA1, LFA2, LFA3, LFA4, LFA5, LFA6}
 (* Total magnitude of lower leaf fluxes that net to zero,
 so twice the gross in or out*)
```

Out[12586]=

```
{1.88783, 2.19085, 2.89773, 3.96802, 5.32484, 5.88378}
```

In[12587]:=

```
LFAErrt = {LFAErr1, LFAErr2, LFAErr3, LFAErr4, LFAErr5, LFAErr6}
 (* Total magnitude of lower leaf fluxes that net to zero,
 so twice the gross in or out*)
```

Out[12587]=

```
{8.38829, 9.79709, 13.1187, 18.2029, 25.0308, 30.0552}
```

In[12588]:=

```
ciAvgRefErrt = {ciAvgRefErr1, ciAvgRefErr2,
  ciAvgRefErr3, ciAvgRefErr4, ciAvgRefErr5, ciAvgRefErr6}
  (* Percent error of average ci calculated from Ocui and ref giasc versus MciAv=
  inverse Fmodel(AkGT), normalized: (ci-true ci)/true ci *)
```

Out[12588]=

```
{-0.692138, -1.12185, -2.63182, -4.15892, -7.7289, -22.5801}
```

In[12589]:=

```
ciAvgCorErrt = {ciAvgCorErr1, ciAvgCorErr2,
  ciAvgCorErr3, ciAvgCorErr4, ciAvgCorErr5, ciAvgCorErr6}
  (* Percent error of average ci calculated from Ocui and ref giasc versus MciAv=
  inverse Fmodel(AkGT), normalized: (ci-true ci)/true ci *)
```

Out[12589]=

```
{-0.692138, -1.07728, -2.4627, -3.79502, -7.00371, -21.2146}
```

In[12590]:=

```
ciUErrt = {ciUErr1, ciUErr2, ciUErr3, ciUErr4, ciUErr5, ciUErr6}
 (* Percent error of Ohmic upper ci versus true areole avg,
 (true-apparent)/true *)
```

Out[12590]=

```
{-0.703424, -1.07312, -2.25748, -3.627, -6.792, -17.4978}
```

In[12591]:=

```
ciLErrt = {ciLErr1, ciLErr2, ciLErr3, ciLErr4, ciLErr5, ciLErr6}
 (* Percent error of Ohmic upper ci versus true areole avg,
 (true-apparent)/true *)
```

Out[12591]=

```
{-0.597015, -0.929505, -2.01447, -3.2187, -6.09398, -16.4436}
```

In[12592]:=

```
ciUCorErrt =
 {ciUCorErr1, ciUCorErr2, ciUCorErr3, ciUCorErr4, ciUCorErr5, ciUCorErr6}
 (* Percent error of Ohmic upper ci versus true areole average,
 (true-apparent)/true *)
```

Out[12592]=

```
{-0.703424, -1.02923, -2.09147, -3.27026, -6.08344, -16.206}
```

In[12593]:=

```
gsuErrt = {gsuErr1, gsuErr2, gsuErr3, gsuErr4, gsuErr5, gsuErr6}
 (* Percent error in gsu if corrected to value expected from MciAv and AkGT,
 (true-apparent)/true.*)
```

Out[12593]=

```
{4.107, 5.98169, 12.0055, 16.7787, 25.8441, 48.0428}
```

In[12594]:=

```
gsuCorErrt =
 {gsuCorErr1, gsuCorErr2, gsuCorErr3, gsuCorErr4, gsuCorErr5, gsuCorErr6}
 (* Percent error in gsu if corrected to value expected from MciAv and AkGT,
 (true-apparent)/true.*)
```

Out[12594]=

$\{5.55105 \times 10^{-14}, 0.235193, 0.843162, 1.70046, 3.13373, 5.2766\}$

In[12595]:=

```
NRMSEUT = {NRMSEU1, NRMSEU2, NRMSEU3, NRMSEU4, NRMSEU5, NRMSEU6}
NRMSELT = {NRMSEL1, NRMSEL2, NRMSEL3, NRMSEL4, NRMSEL5, NRMSEL6}
```

Out[12595]=

```
{0.249599, 0.290878, 0.382079, 0.491427, 0.640078, 0.821242}
```

Out[12596]=

```
{0.249599, 0.290878, 0.382079, 0.491427, 0.640078, 0.821242}
```

In[12597]:=

```
RMSEUT = {RMSEU1, RMSEU2, RMSEU3, RMSEU4, RMSEU5, RMSEU6}
RMSELT = {RMSEL1, RMSEL2, RMSEL3, RMSEL4, RMSEL5, RMSEL6}
```

Out[12597]=

```
{0.149761, 0.16729, 0.210576, 0.258176, 0.320035, 0.390163}
```

Out[12598]=

```
{0.149761, 0.16729, 0.210576, 0.258176, 0.320035, 0.390163}
```

In[12599]:=

```
NOdcit = {NOdci1, NOdci2, NOdci3, NOdci4, NOdci5, NOdci6}
```

Out[12599]=

```
{1.0561, 1.0767, 1.13363, 1.22156, 1.38124, 1.6453}
```

In[12600]:=

```
OgmErrt = {OgmErr1, OgmErr2, OgmErr3, OgmErr4, OgmErr5, OgmErr6}
```

Out[12600]=

```
{2.00498, 3.11426, 6.85056, 10.1849, 17.1406, 37.3204}
```

In[12601]:=

```
OgmRefErrt =
 {OgmRefErr1, OgmRefErr2, OgmRefErr3, OgmRefErr4, OgmRefErr5, OgmRefErr6}
```

Out[12601]=

```
{2.00498, 3.19627, 7.13528, 10.748, 18.0776, 38.288}
```

In[12602]:=

```
OgmCorErrt =
 {OgmCorErr1, OgmCorErr2, OgmCorErr3, OgmCorErr4, OgmCorErr5, OgmCorErr6}
```

Out[12602]=

```
{2.00498, 3.0732, 6.70754, 9.9007, 16.6641, 36.8252}
```

In[12603]:=

```
OgiascErrt =
 {OgiascErr1, OgiascErr2, OgiascErr3, OgiascErr4, OgiascErr5, OgiascErr6}
```

Out[12603]=

```
{5.3123, 7.12373, 11.7881, 18.1377, 27.6011, 39.2207}
```

In[12604]:=

```
MgmkErrt = {MgmkErr1, MgmkErr2, MgmkErr3, MgmkErr4, MgmkErr5, MgmkErr6}
```

Out[12604]=

$\{-4.16334 \times 10^{-16}, -8.32667 \times 10^{-16}, -1.11022 \times 10^{-15},$
$-1.52656 \times 10^{-15}, -2.77556 \times 10^{-16}, -6.93889 \times 10^{-16}\}$

In[12605]:=

```
MgiasckErrt =
 {MgiasckErr1, MgiasckErr2, MgiasckErr3, MgiasckErr4, MgiasckErr5, MgiasckErr6}
```

Out[12605]=

$\{-1.83822 \times 10^{-15}, 4.24205 \times 10^{-16}, 8.9083 \times 10^{-15},$
$2.06446 \times 10^{-14}, -3.67644 \times 10^{-15}, 3.67644 \times 10^{-15}\}$

#### Data plots

In[12606]:=

```
pɤ = ListPlot[Transpose[{NRMSEUT, 1 / ɤtt}], PlotStyle → Black, PlotRange → All];
(* Total true R for whole leaf inert gas *)
```

In[12607]:=

```
pgs = ListPlot[Transpose[{NRMSEUT, 1 / gstt}], PlotStyle → Blue, PlotRange → All];
(* Ohmic Rs upper and lower added in series *)
```

In[12608]:=

```
pgm = ListPlot[Transpose[{NRMSEUT, 1 / gmt}], PlotStyle → Green];
(* Diff of total minus sum of surfaces gives ohmic est of Rgias *)
```

In[12609]:=

```
pOgias =
  ListPlot[Transpose[{NRMSEUT, Ogiast / gias}], PlotStyle → Red, Joined → True];
(* gias is ɤm true water ias conductance *)
```

#### Distributions

In[12610]:=

```
Show[p1, p2, p3, p4, p5, p6, pd6, pd2, pd3, pd4, pd5, pd1, PlotRange → All,
 AxesStyle → Directive[Black, 28], PlotStyle → {Thick}, AspectRatio → 1]
```

Out[12610]=

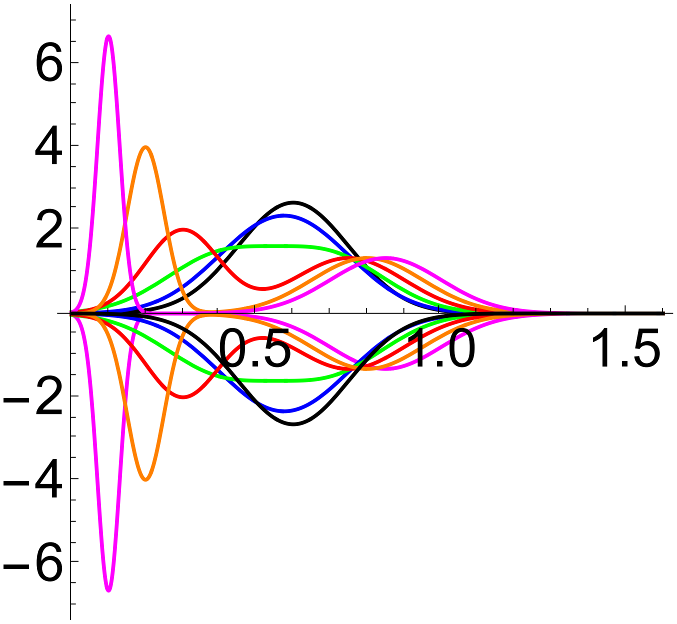

In[12611]:=

```
Show[pu1, pu2, pu3, pu4, pu5, pu6, AxesStyle → Directive[Black, 18], PlotRange → All]
Show[pl6, pl2, pl3, pl4, pl5, pl1, AxesStyle → Directive[Black, 18], PlotRange → All]
Show[pT1, pT2, pT3, pT4, pT5, pT6, AxesStyle → Directive[Black, 18],
 PlotRange → {{0, 100}, {0, 2}}, AxesOrigin → {0, 0}]
```

Out[12611]=

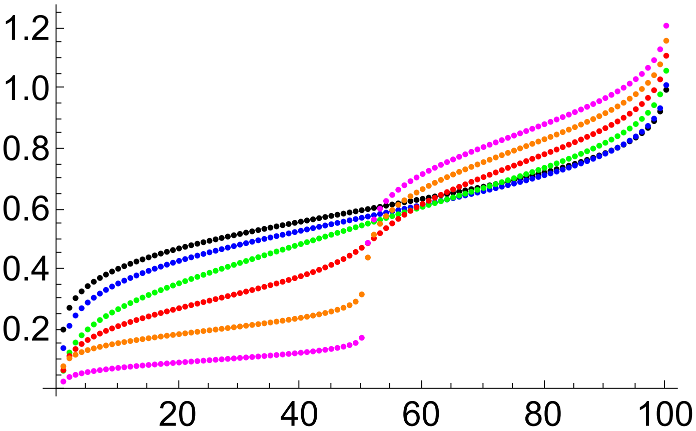


Out[12612]=

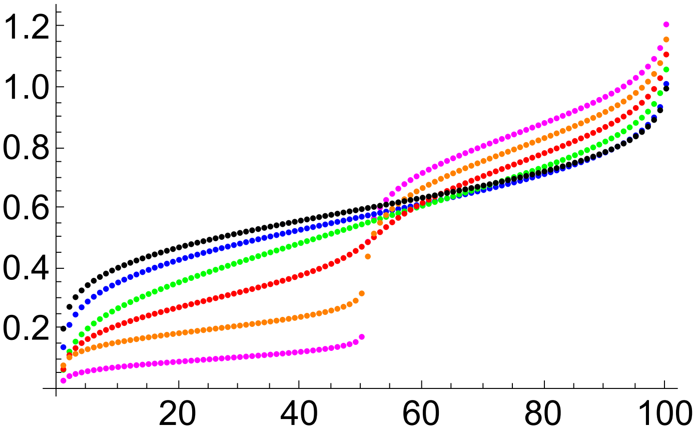


Out[12613]=

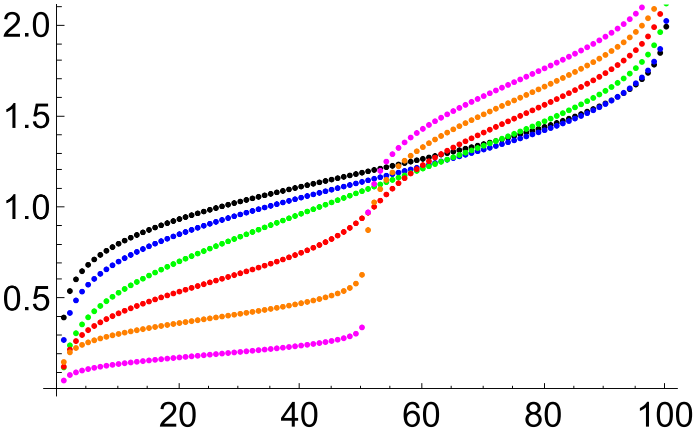

#### A/ci plots

In[12614]:=

```
Show[fmAccP1, OAciavgP1, OciavgPref1, OciavgPref2, OciavgPref3, OciavgPref4,
 OciavgPref5, OciavgPref6, PlotRange → {{.00032, .00035}, {.000018, .000027}},
 AxesOrigin → {.00032, .000018}, AxesStyle → Directive[Black, 28],
 PlotStyle → {Black, Thick}, ImageSize → 800, AspectRatio → 2 / 3 ]
```

Out[12614]=

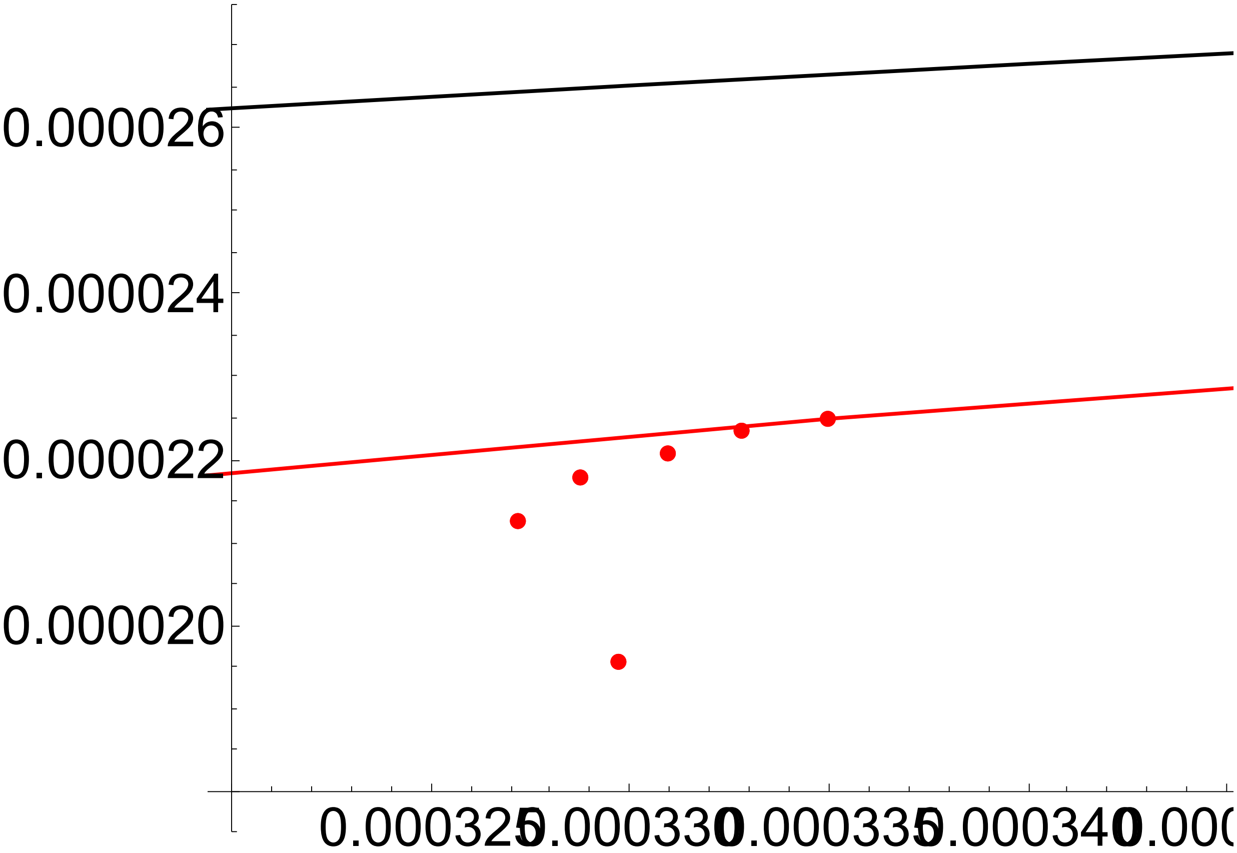

In[12615]:=

```
Show[fmAccP1, OAciuP1, OcuiP1, OcuiP2, OcuiP3, OcuiP4, OcuiP5,
 OcuiP6, PlotRange → {{.00032, .00035}, {.000017, .0000265}},
 AxesOrigin → {.00032, .000017}, AxesStyle → Directive[Black, 28],
 PlotStyle → {Black, Thick}, ImageSize → 800, AspectRatio → 2 / 3]
```

Out[12615]=

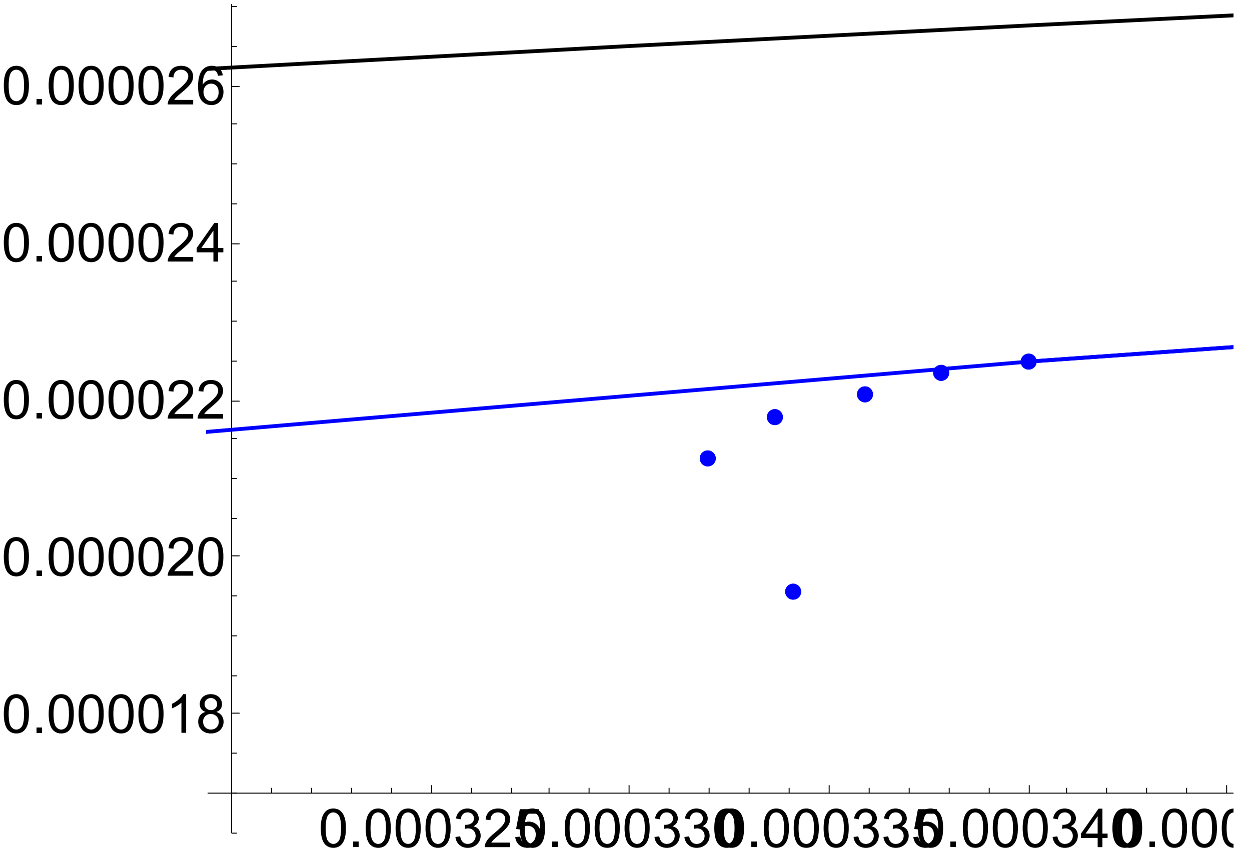

In[12616]:=

```
Show[scfmAciP, AUciUkP, AciUkP, AcikP, scOcuiP,
 scOciavgPref, PlotRange → All, AxesOrigin → {0, 0},
 AxesStyle → Directive[Black, 28], ImageSize → 600, AspectRatio → 1]
```

Out[12616]=

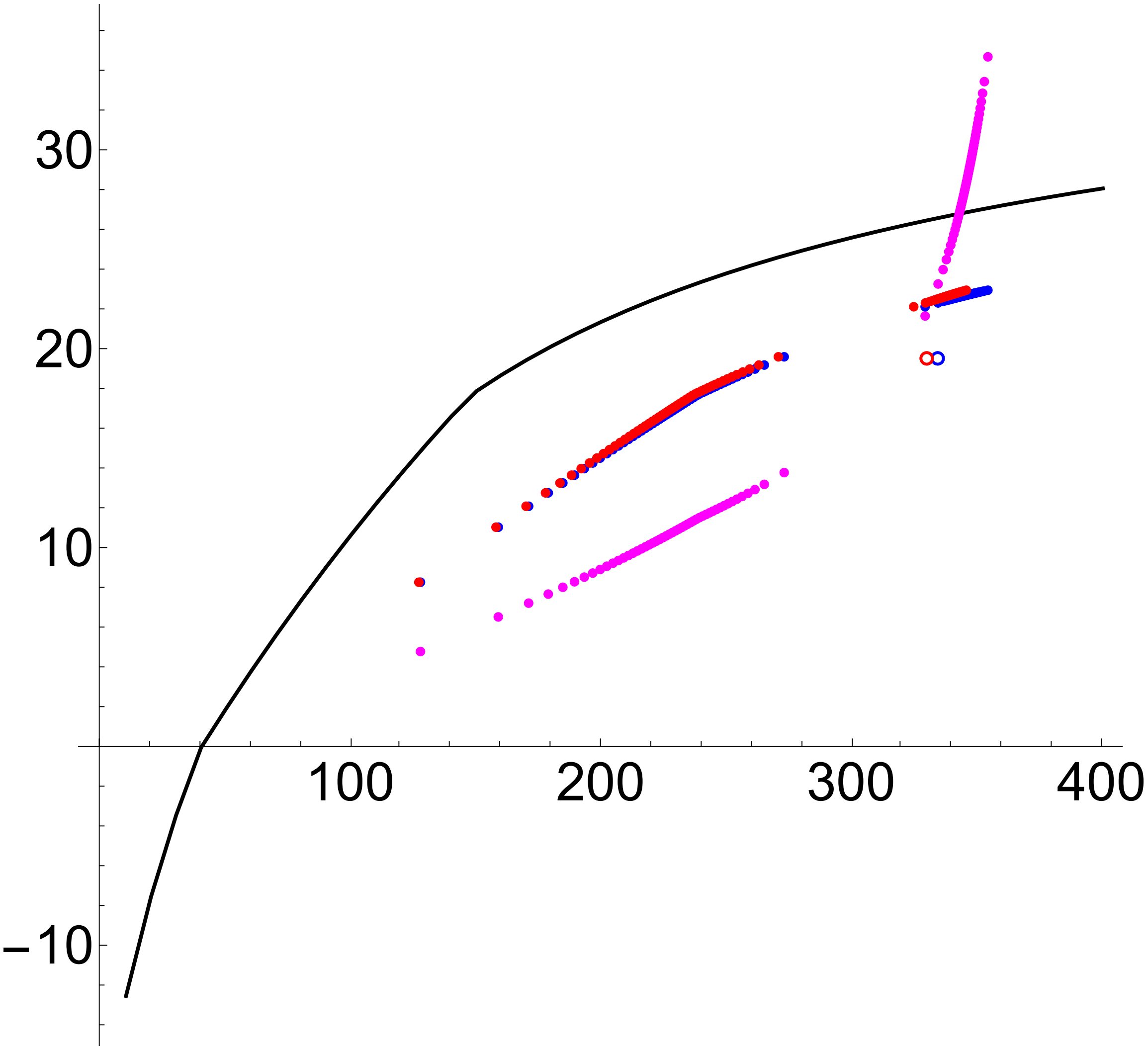


In[12617]:=

```
(*Show[fmAciP1, McikMP1, McikMP2, McikMP3,
 McikMP4, McikMP5, McikMP6, PlotRange → All,
 AxesStyle → Directive[Black, 28], PlotStyle → {Black, Thick} ]*)
```

In[12618]:=

```
(*Show[fmAciP1, MciAvP1, MciAvP2, MciAvP3,
 MciAvP4, MciAvP5, MciAvP6, PlotRange → All,
 AxesStyle → Directive[Black, 28], PlotStyle → {Black, Thick} ]*)
```

In[12619]:=

```
Show[pγ, pgs, pgm, AxesOrigin → {0.125, 0},
 PlotRange → All, AxesStyle → Directive[Black, 28],
 PlotStyle → {Thick}, ImageSize → 500, AspectRatio → 1]
```

Out[12619]=

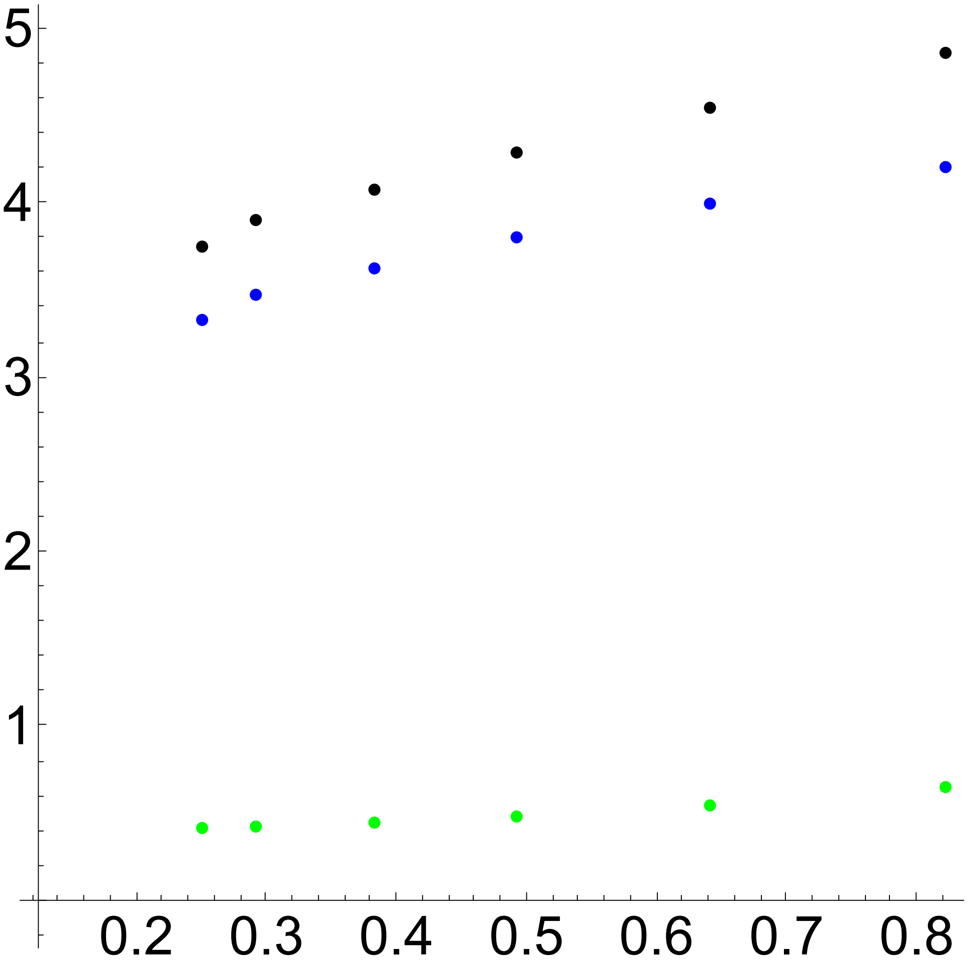

#### Check that true areole mean ci’s recover true material properties gm, giasc

In[12620]:=

```
ListPlot[Transpose[{NRMSEUT, MgmkErrt}],
 AxesStyle → Directive[Black, 28], PlotRange → All, PlotStyle → {Black, Thick},
 ImageSize → 600, AspectRatio → 1, AxesOrigin → {0, 0}]
```

Out[12620]=

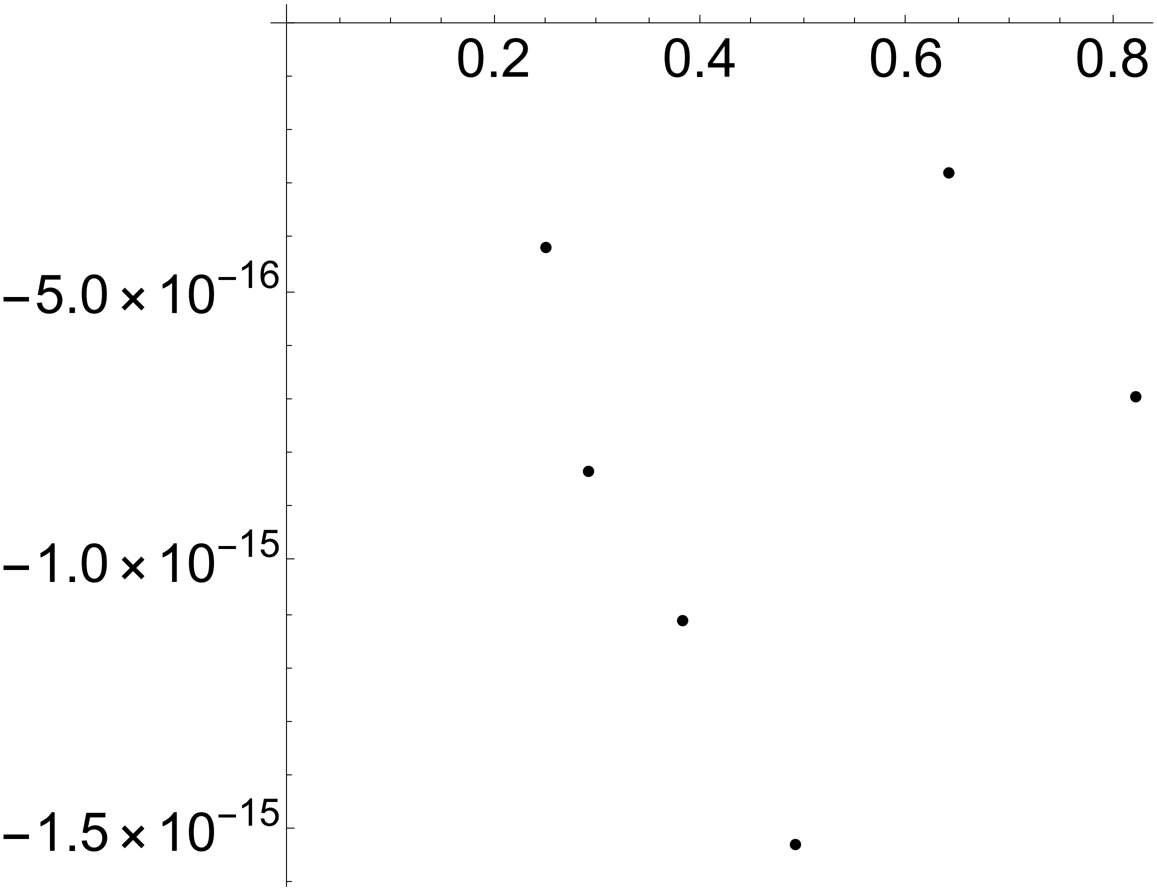

In[12621]:=

```
ListPlot[Transpose[{NRMSEUT, MgiasckErrt}],
 AxesStyle → Directive[Black, 28], PlotRange → All, PlotStyle → {Black, Thick},
 ImageSize → 600, AspectRatio → 1, AxesOrigin → {0, 0}]
```

Out[12621]=

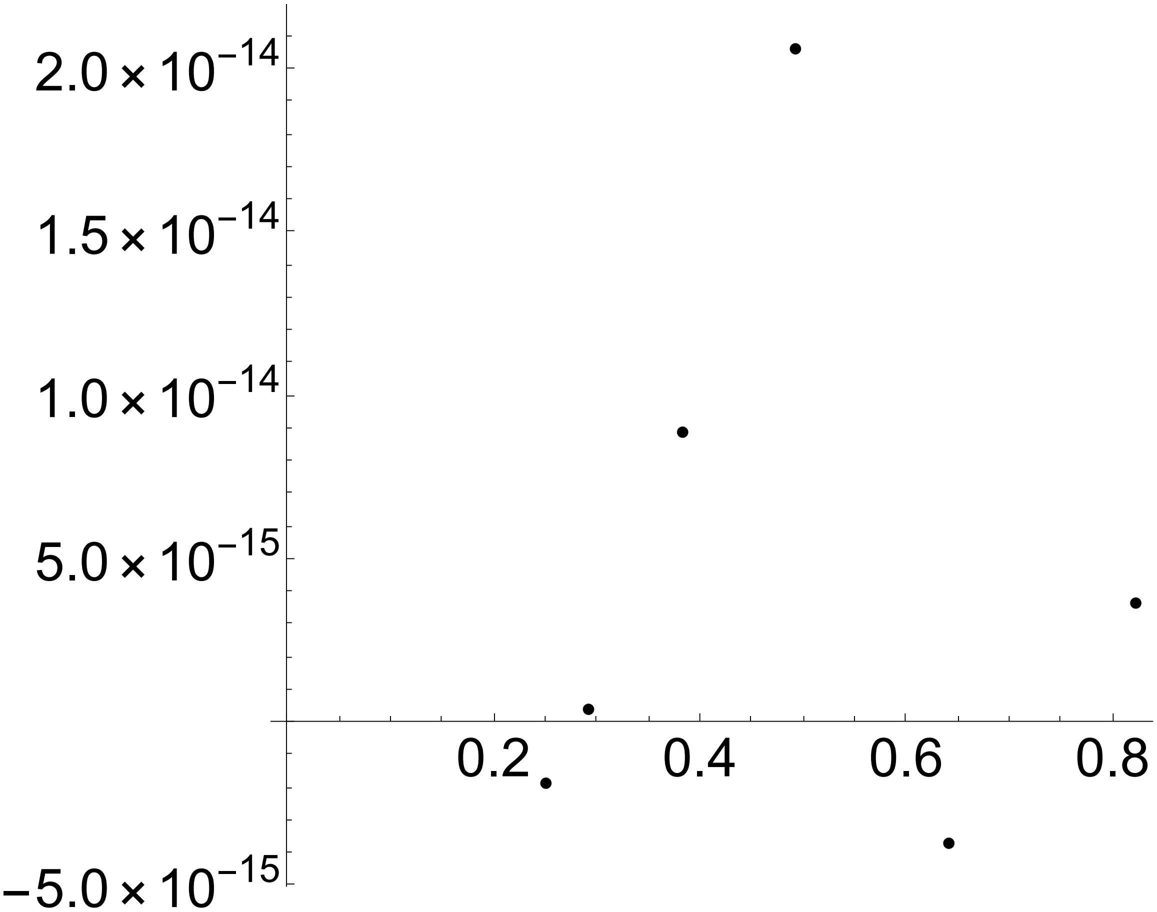

#### Errors in GX inferred ci (using ciL=clow) versus true areole means

In[12622]:=

```
ListPlot[Transpose[{NRMSEUT, -ciUErrt}], AxesStyle → Directive[Black, 28],
 PlotRange → {{0.125, 0.9}, {0, 20}}, PlotStyle → {Black, Thick},
 ImageSize → 600, AspectRatio → 1, AxesOrigin → {0.125, 0}]
```

Out[12622]=

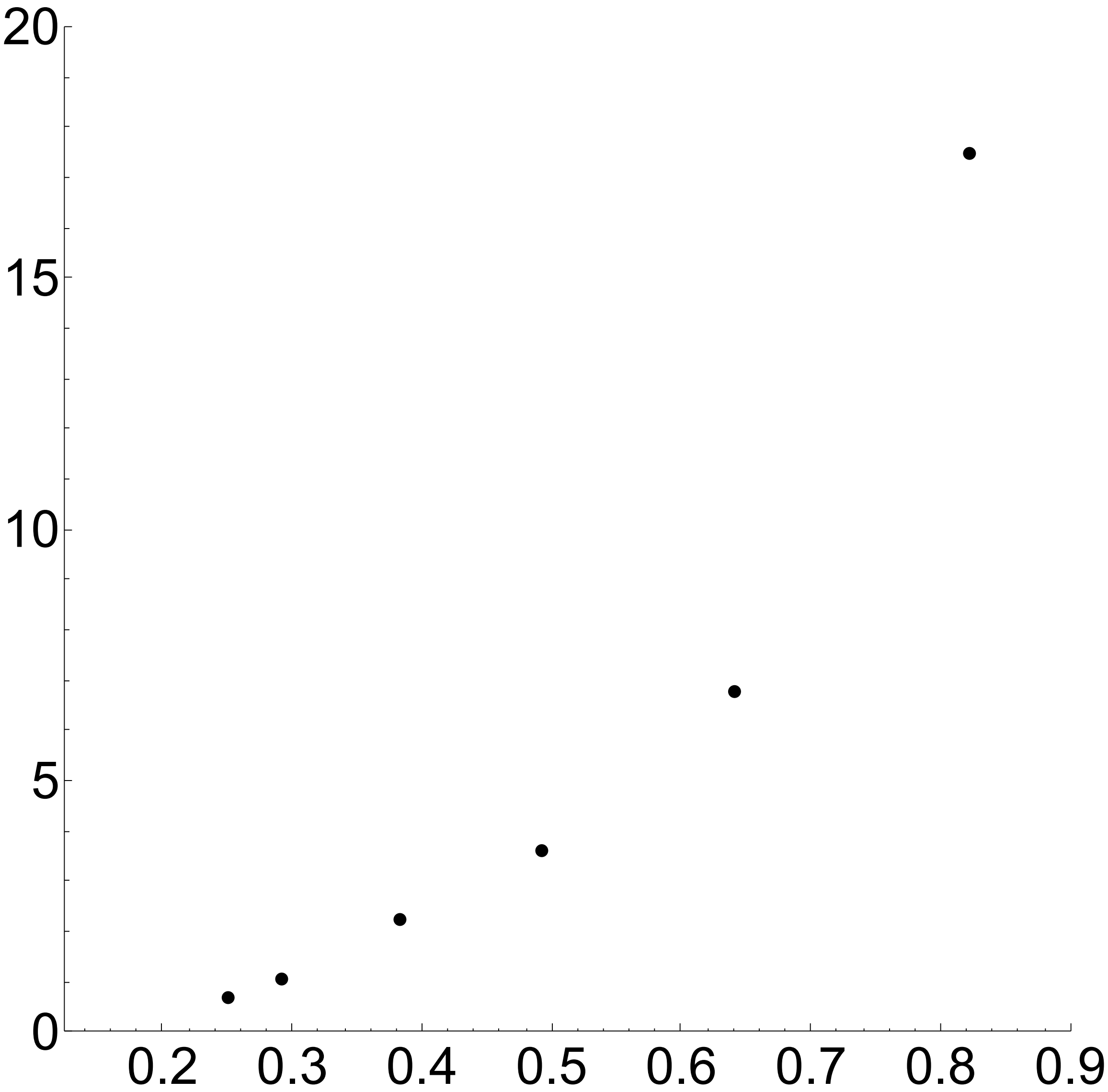

In[12623]:=

```
ListPlot[Transpose[{NRMSEUT, -ciLErrt}], AxesStyle → Directive[Black, 28],
 PlotRange → {{0.125, 0.9}, {0, 20}}, PlotStyle → {Black, Thick},
 ImageSize → 600, AspectRatio → 1, AxesOrigin → {0.125, 0}]
```

Out[12623]=

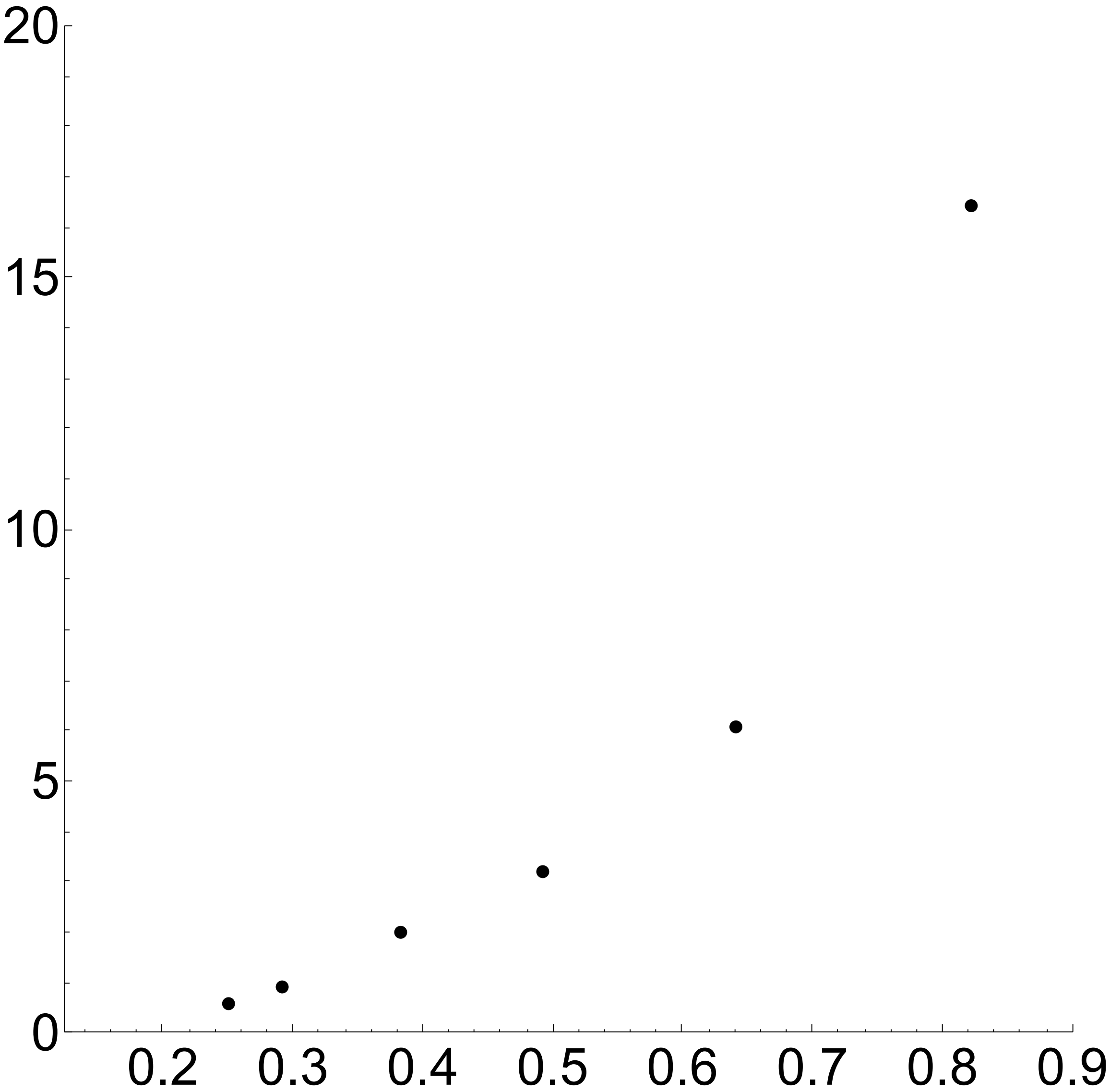

#### Turn NOdci into error as true-ob/true?

In[12624]:=

```
ListPlot[Transpose[{NRMSEUT, NOdcit}], AxesStyle → Directive[Black, 28],
 PlotRange → {{0.125, 0.9}, {0, 2}}, PlotStyle → {Black, Thick},
 ImageSize → 600, AspectRatio → 1, AxesOrigin → {0.125, 0}]
```

Out[12624]=

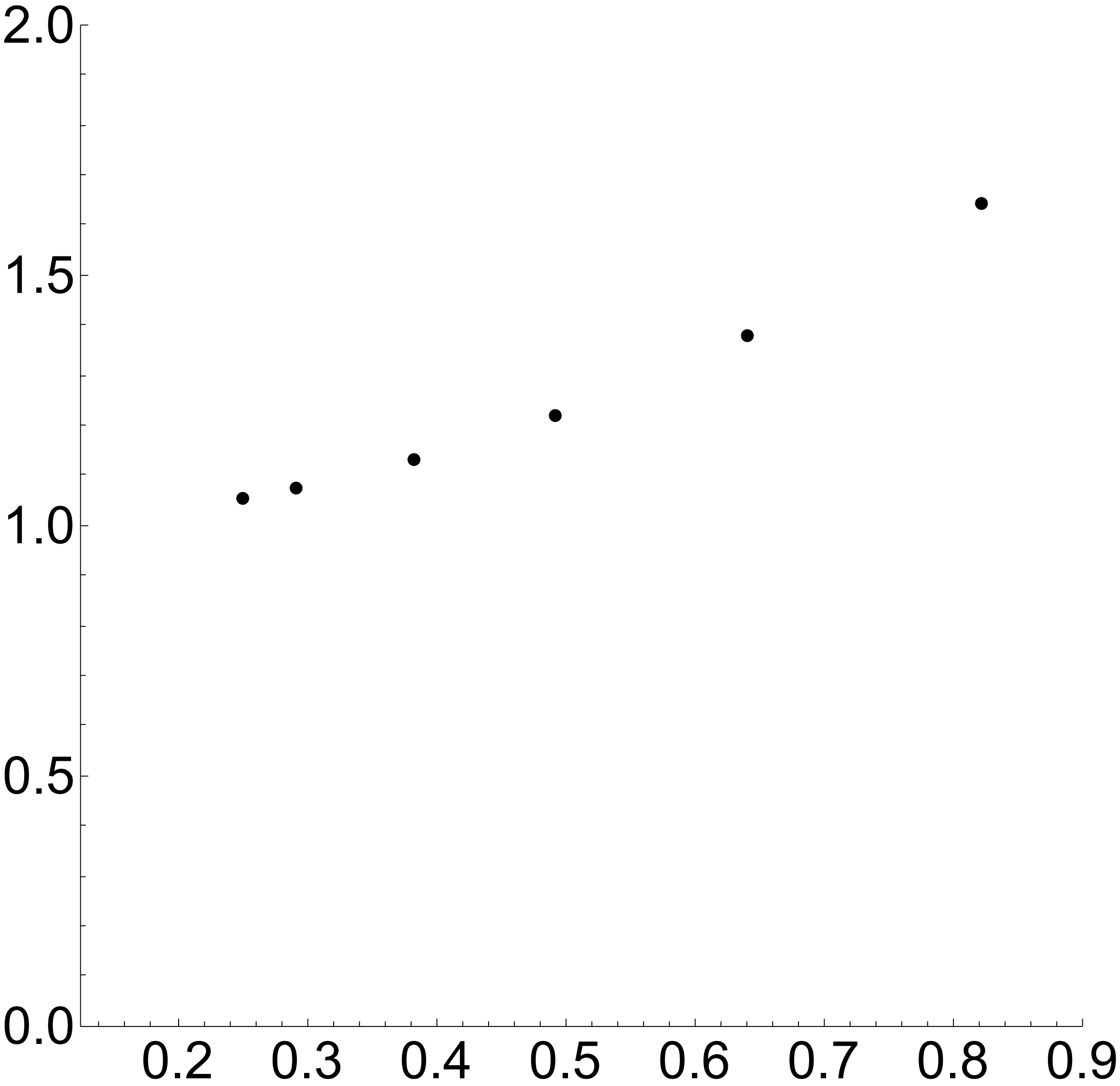

#### Absolute lower co2 flux as proportion of A total (upper surface flux as net lower zero)

In[12625]:=

```
ListPlot[Transpose[{NRMSEUT, LFAErrt}], AxesStyle → Directive[Black, 28],
 PlotRange → {{0.125, 0.9}, {0, 50}}, PlotStyle → {Black, Thick},
 ImageSize → 600, AspectRatio → 1, AxesOrigin → {0.125, 0}]
```

Out[12625]=

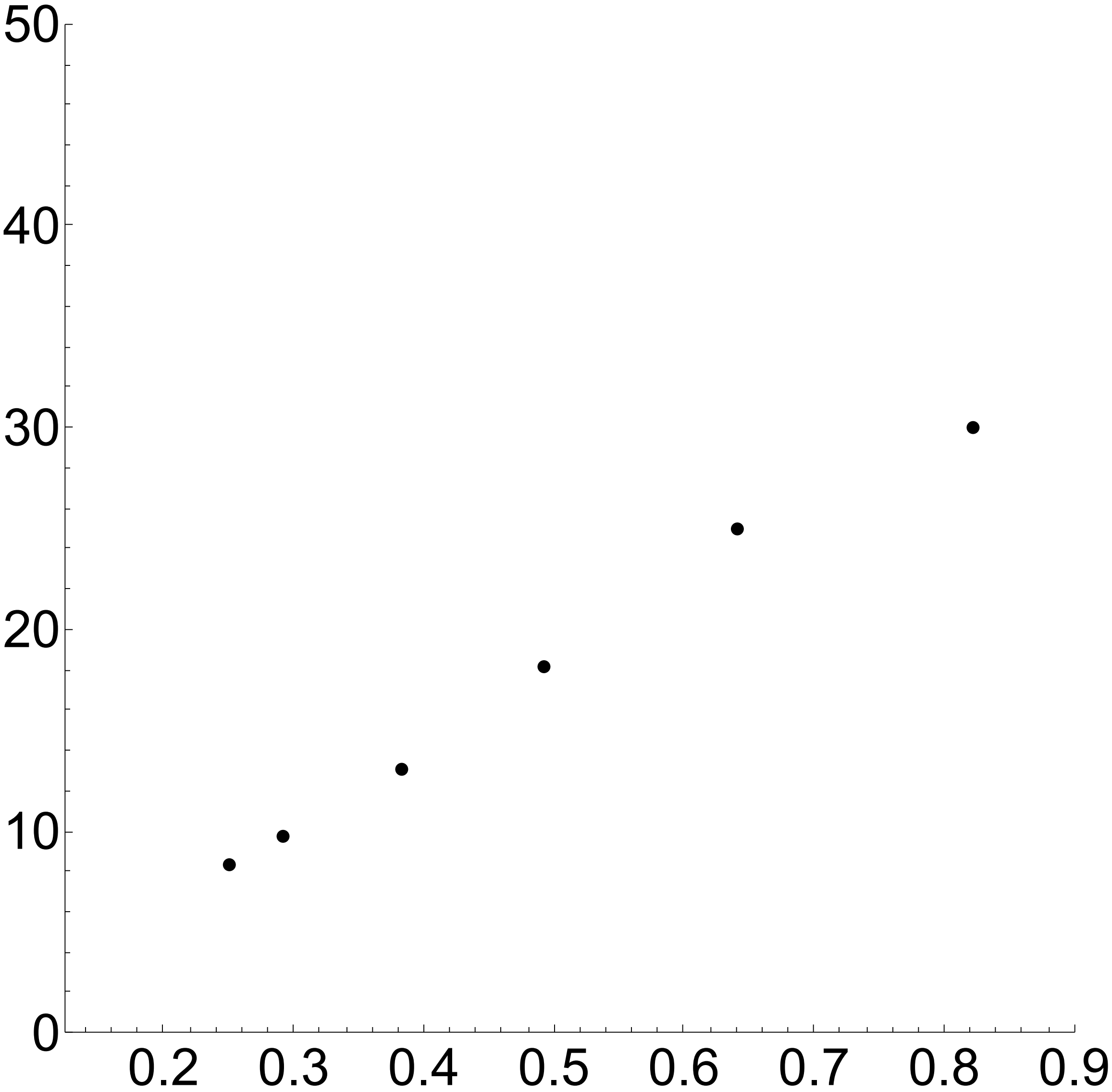

#### Errors in GX inferred conductances versus true (specified) properties

In[12626]:=

```
ListPlot[Transpose[{NRMSEUT, -gsuErrt}], AxesStyle → Directive[Black, 28],
 PlotRange → {{0.125, 0.9}, {0, -60}}, PlotStyle → {Black, Thick},
 ImageSize → 600, AspectRatio → 1, AxesOrigin → {0.125, -60}]
```

Out[12626]=

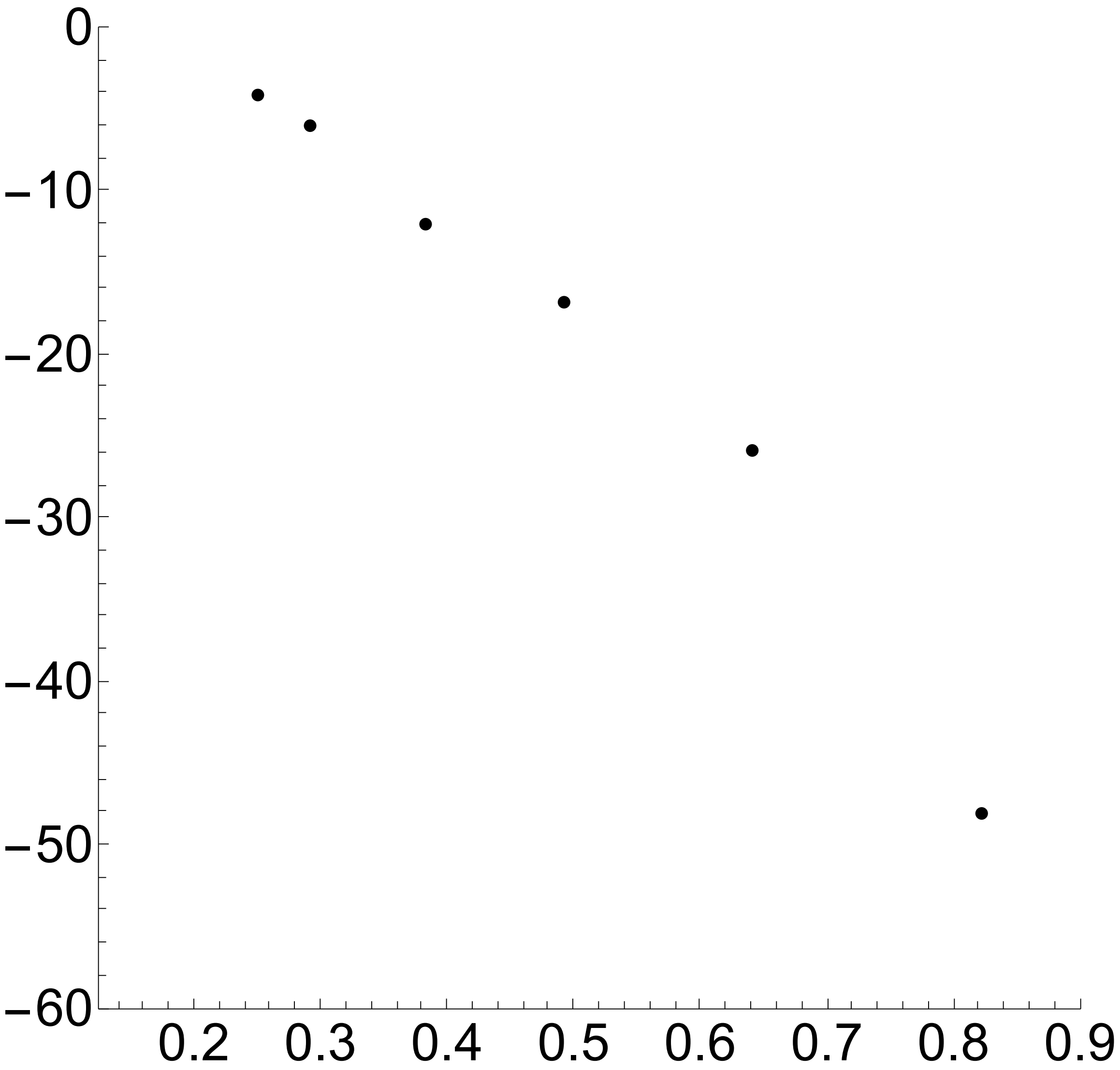

In[12627]:=

```
ListPlot[Transpose[{NRMSEUT, -OgiascErrt}], AxesStyle → Directive[Black, 28],
 PlotRange → {{0.125, 0.9}, {0, -60}}, PlotStyle → {Black, Thick},
 ImageSize → 600, AspectRatio → 1, AxesOrigin → {0.125, -60}]
```

Out[12627]=

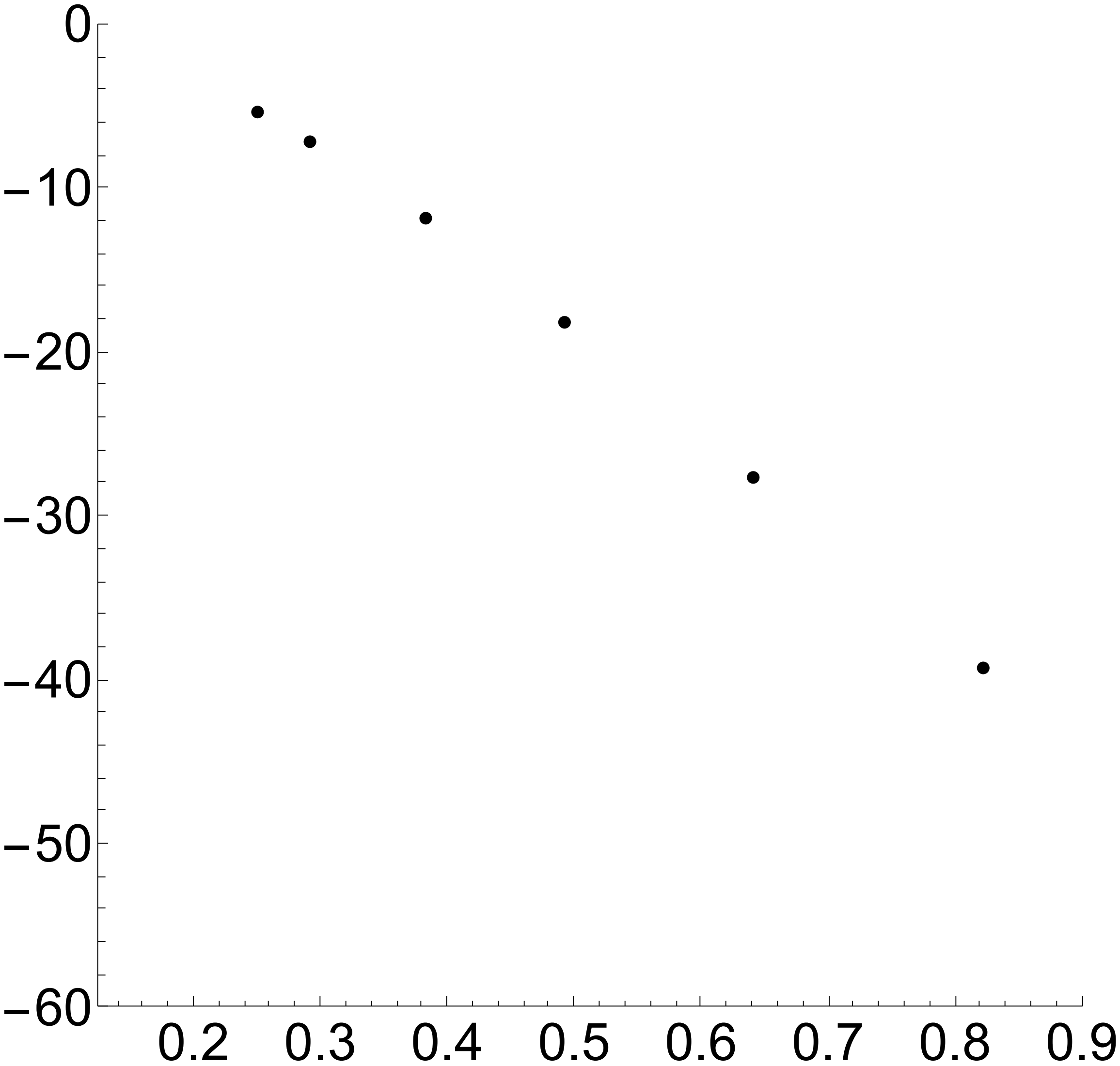

In[12628]:=

```
ListPlot[Transpose[{NRMSEUT, -OgmErrt}], AxesStyle → Directive[Black, 28],
 PlotRange → {{0.125, 0.9}, {0, -40}}, PlotStyle → {Black, Thick},
 ImageSize → 600, AspectRatio → 1, AxesOrigin → {0.125, -40}]
```

Out[12628]=

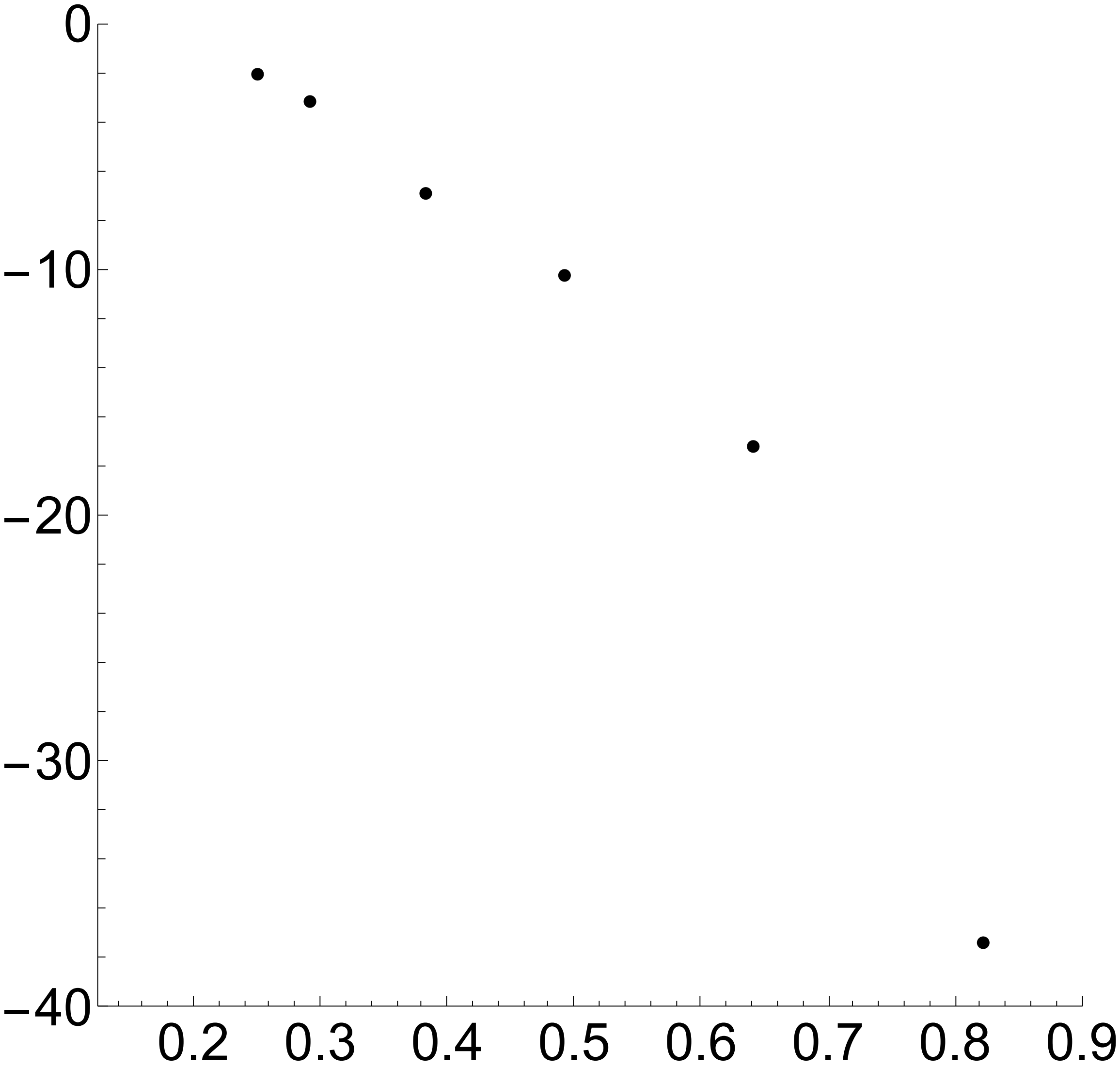


Errors in corrected GX inferences that make use of giascRef gias (assumed invariant) and cil=clow (zero net lower A):

1. Assume giasc invariant as anatomical and so walk up from clow to find corrected ciu
2. A is true: use A and corrected ciu to find ‘unsaturation’ corrected gsu
3. Walk down to find corrected ciavg using corrected ciu and giascREf
4. Inverse FM of A finds cc which with corrected ciavg and A defines gm corrected

In[12629]:=

```
ListPlot[Transpose[{NRMSEUT, ciUCorErrt}], AxesStyle → Directive[Black, 28],
 PlotRange → {{0.125, 0.9}, {0, -20}}, PlotStyle → {Black, Thick},
 ImageSize → 600, AspectRatio → 1, AxesOrigin → {0.125, -20}]
```

Out[12629]=

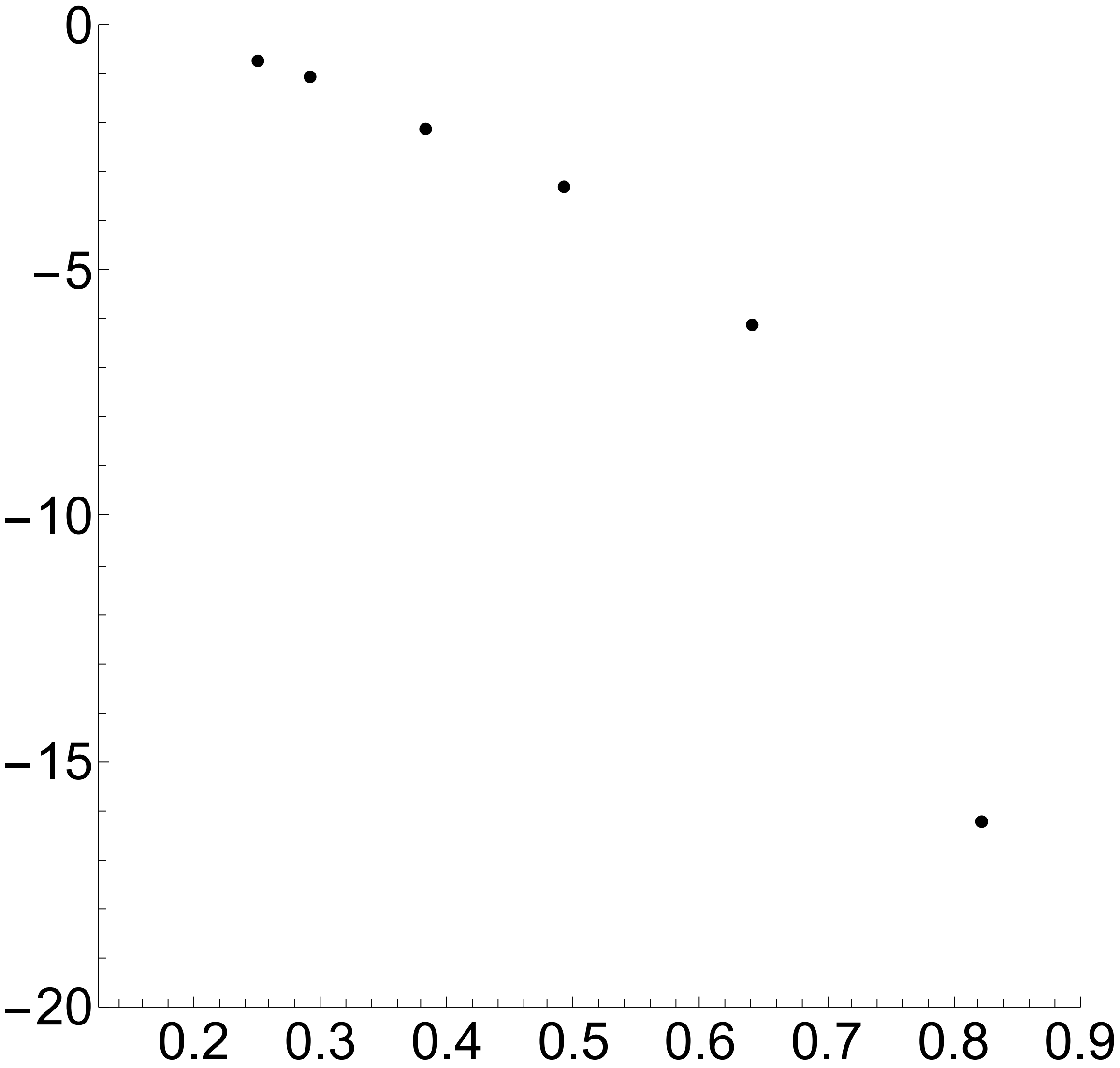

In[12630]:=

```
ListPlot[Transpose[{NRMSEUT, gsuCorErrt}], AxesStyle → Directive[Black, 28],
 PlotRange → {{0.125, 0.9}, {-0.5, 30}}, PlotStyle → {Black, Thick},
 ImageSize → 600, AspectRatio → 1, AxesOrigin → {0.125, -0.5}]
```

Out[12630]=

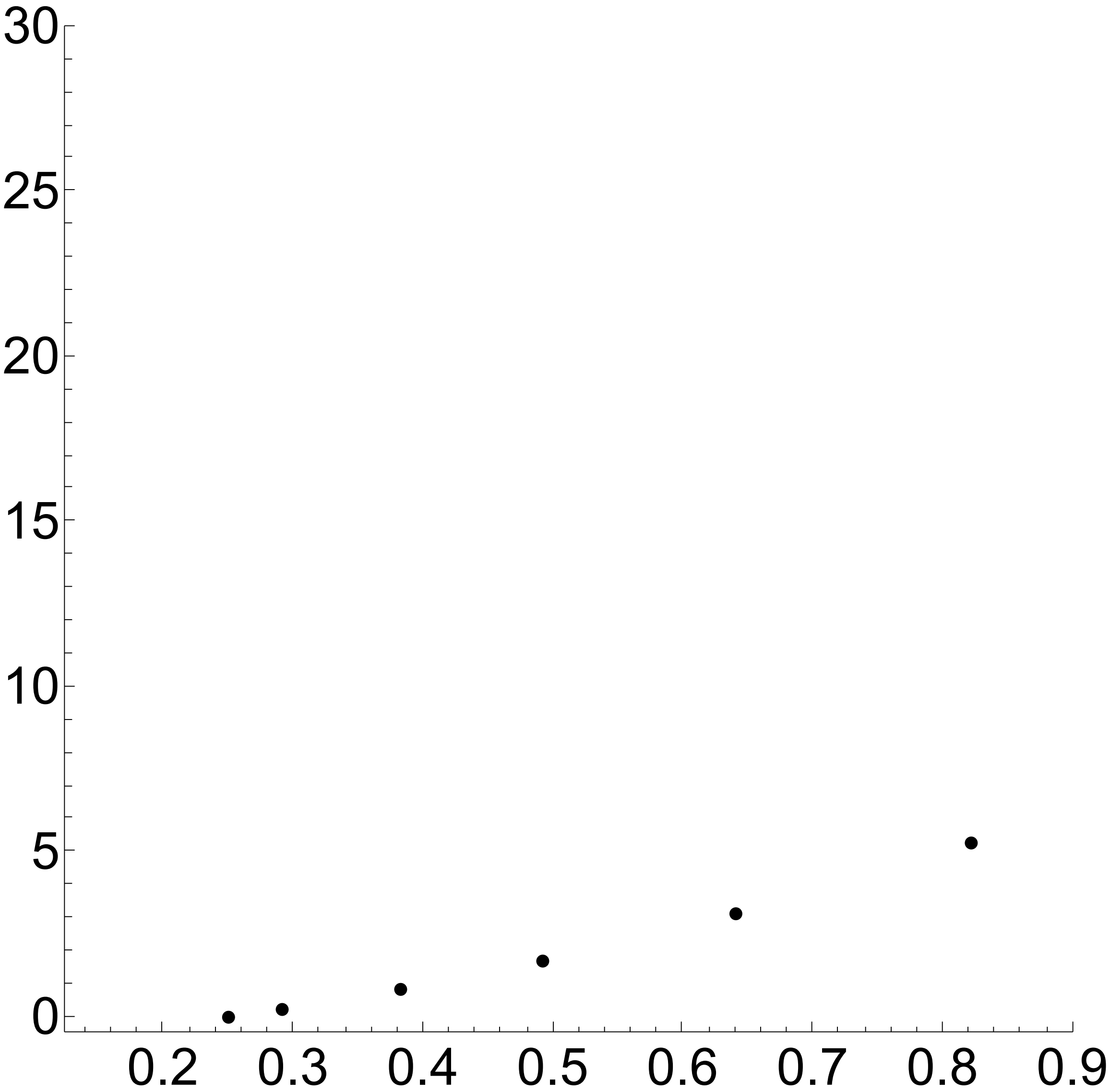

In[12631]:=

```
ListPlot[Transpose[{NRMSEUT, OgmCorErrt}], AxesStyle → Directive[Black, 28],
 PlotRange → {{0.125, 0.9}, {0, 40}}, PlotStyle → {Black, Thick},
 ImageSize → 600, AspectRatio → 1, AxesOrigin → {0.125, 0}]
```

Out[12631]=

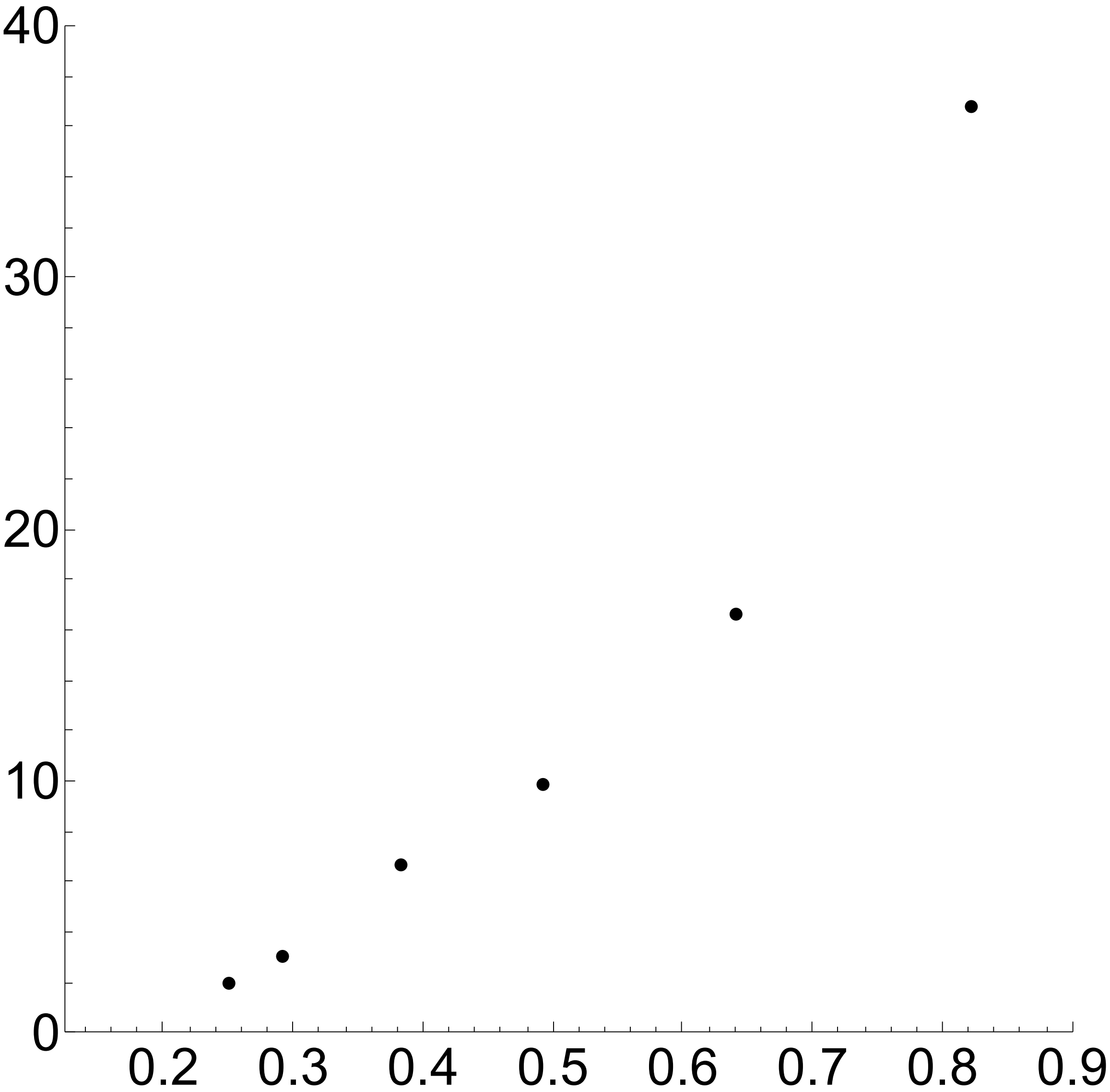

#### Variables plotted versus states

In[12632]:=

```
ListPlot[10^6 Odcit, AxesOrigin → {0, 0}, AxesStyle → Directive[Black, 28],
 PlotStyle → {Black, Thick}, ImageSize → 600, AspectRatio → 1]
```

Out[12632]=

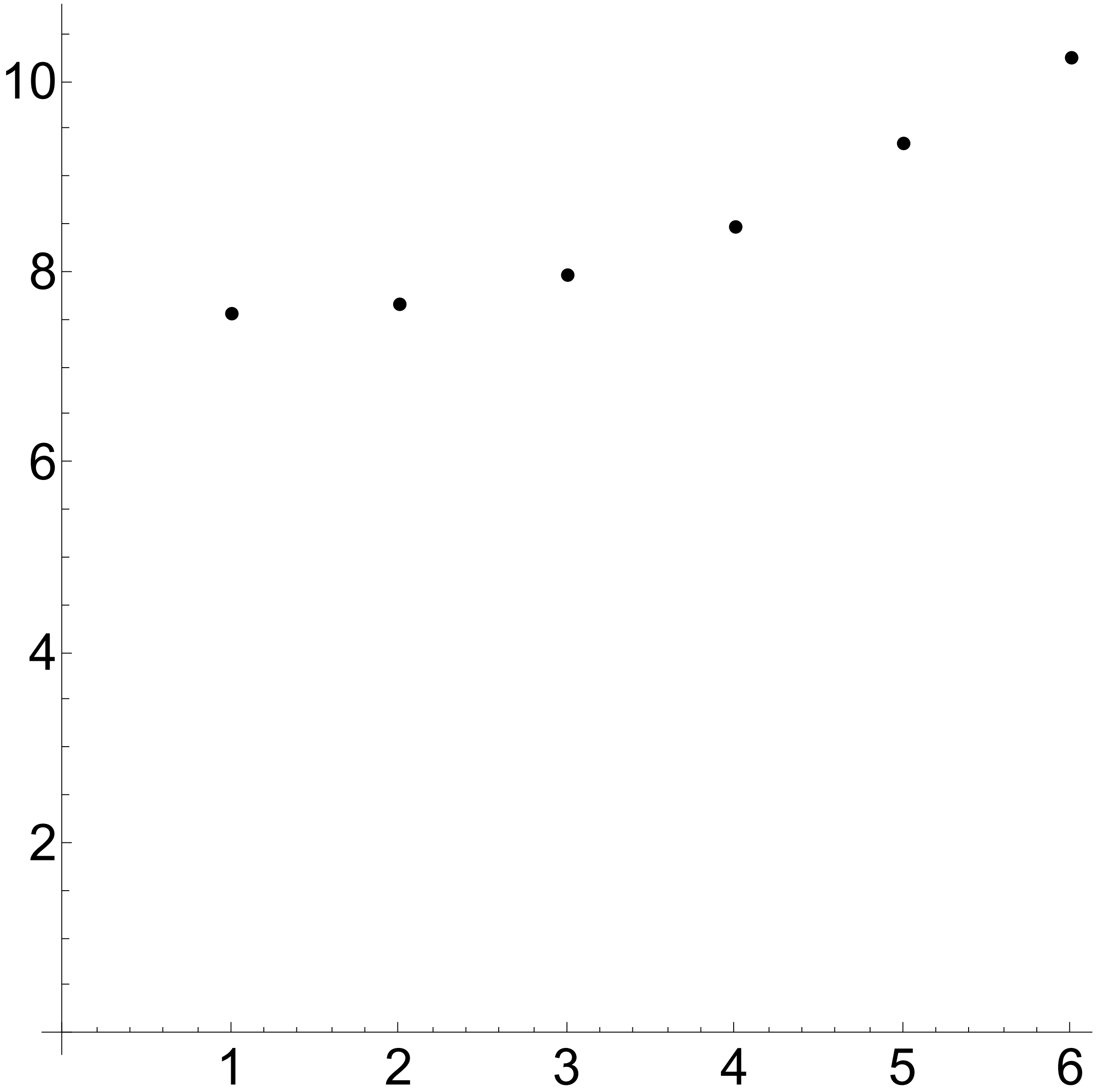

In[12633]:=

```
ListPlot[AkGTt, AxesStyle → Directive[Black, 28],
 PlotStyle → {Black, Thick}, ImageSize → 600, AspectRatio → 1]
```

Out[12633]=

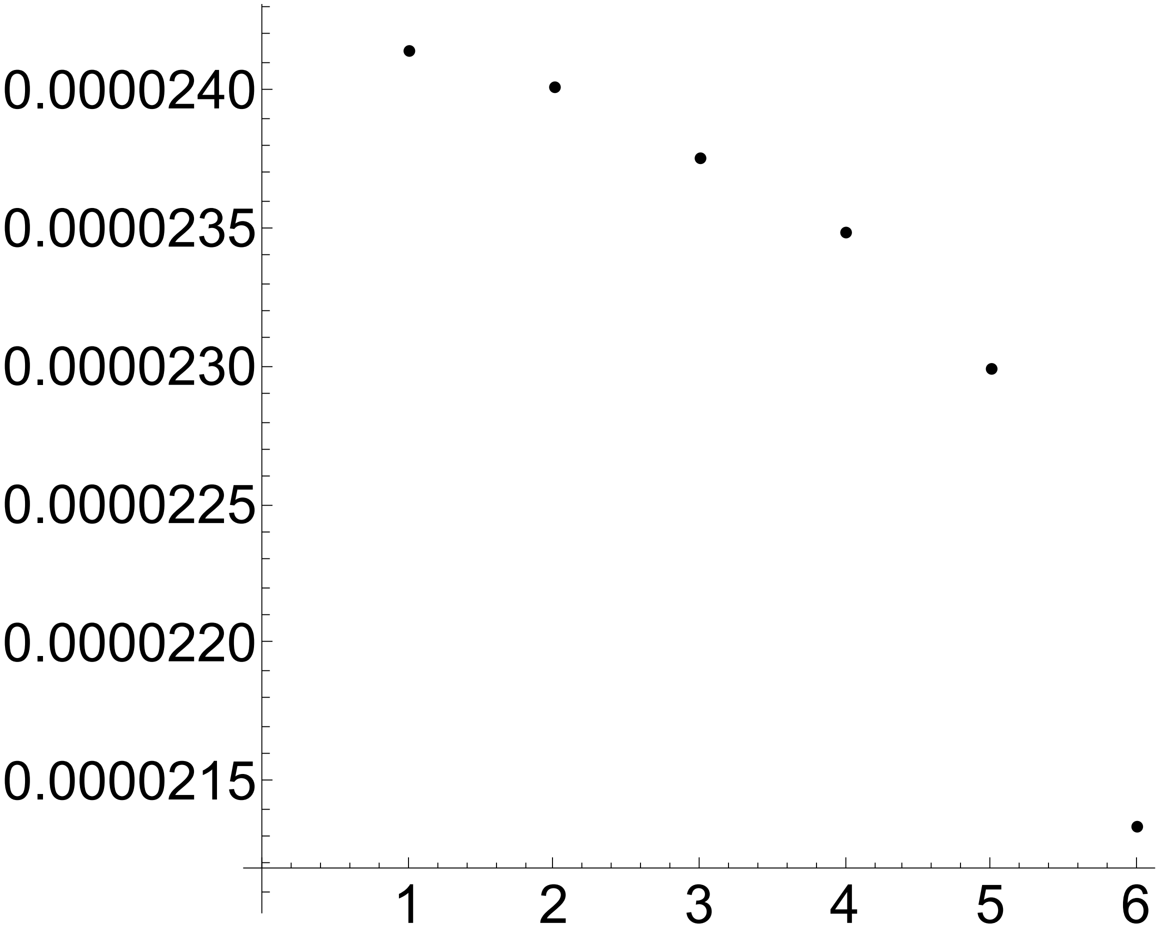

In[12634]:=

```
ListPlot[Egst, AxesStyle → Directive[Black, 28],
 PlotStyle → {Black, Thick}, ImageSize → 600, AspectRatio → 1]
```

Out[12634]=

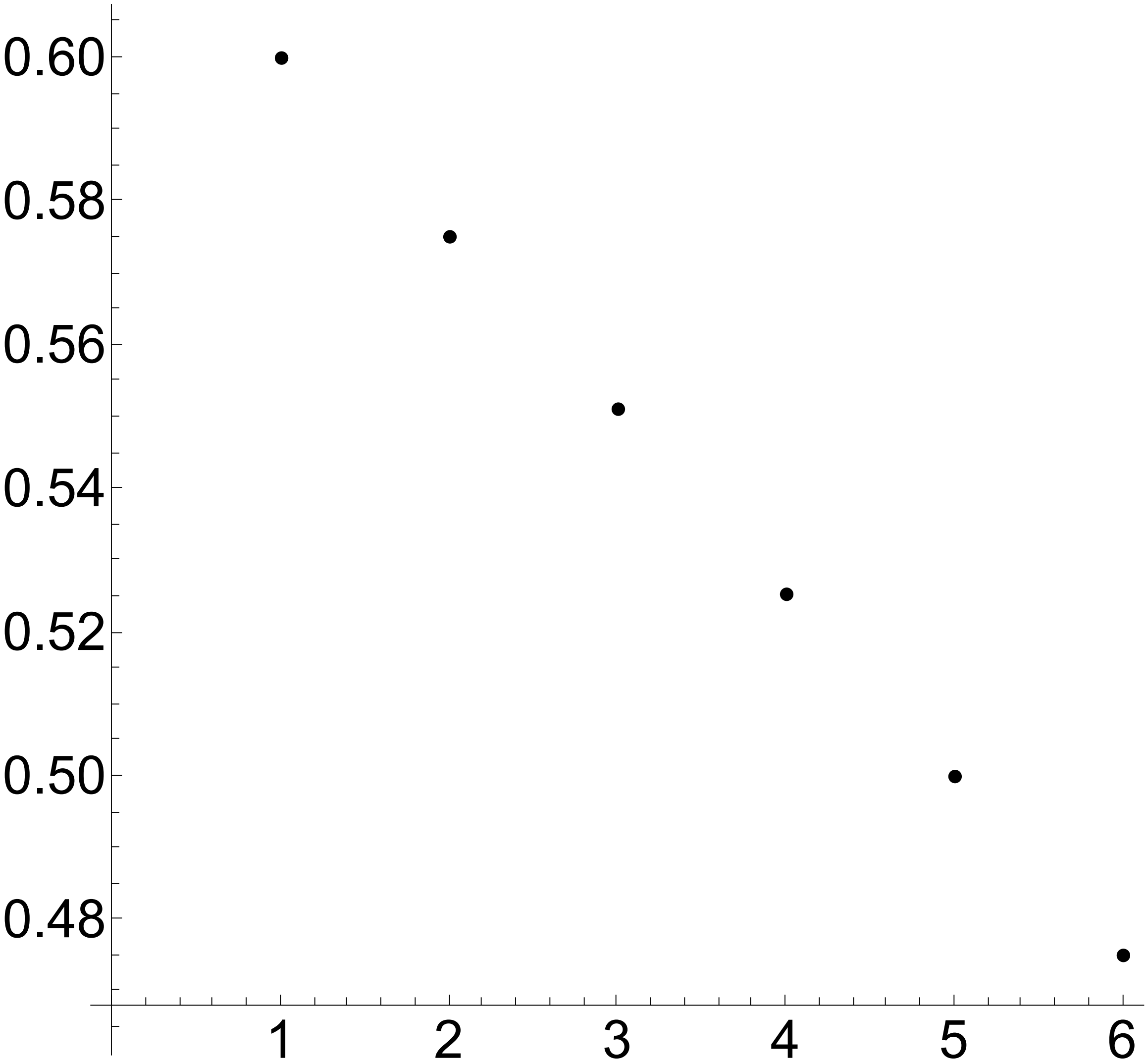

In[12635]:=

```
ListPlot[ciUErrt, AxesStyle → Directive[Black, 28],
 PlotStyle → {Black, Thick}, ImageSize → 600, AspectRatio → 1]
```

Out[12635]=

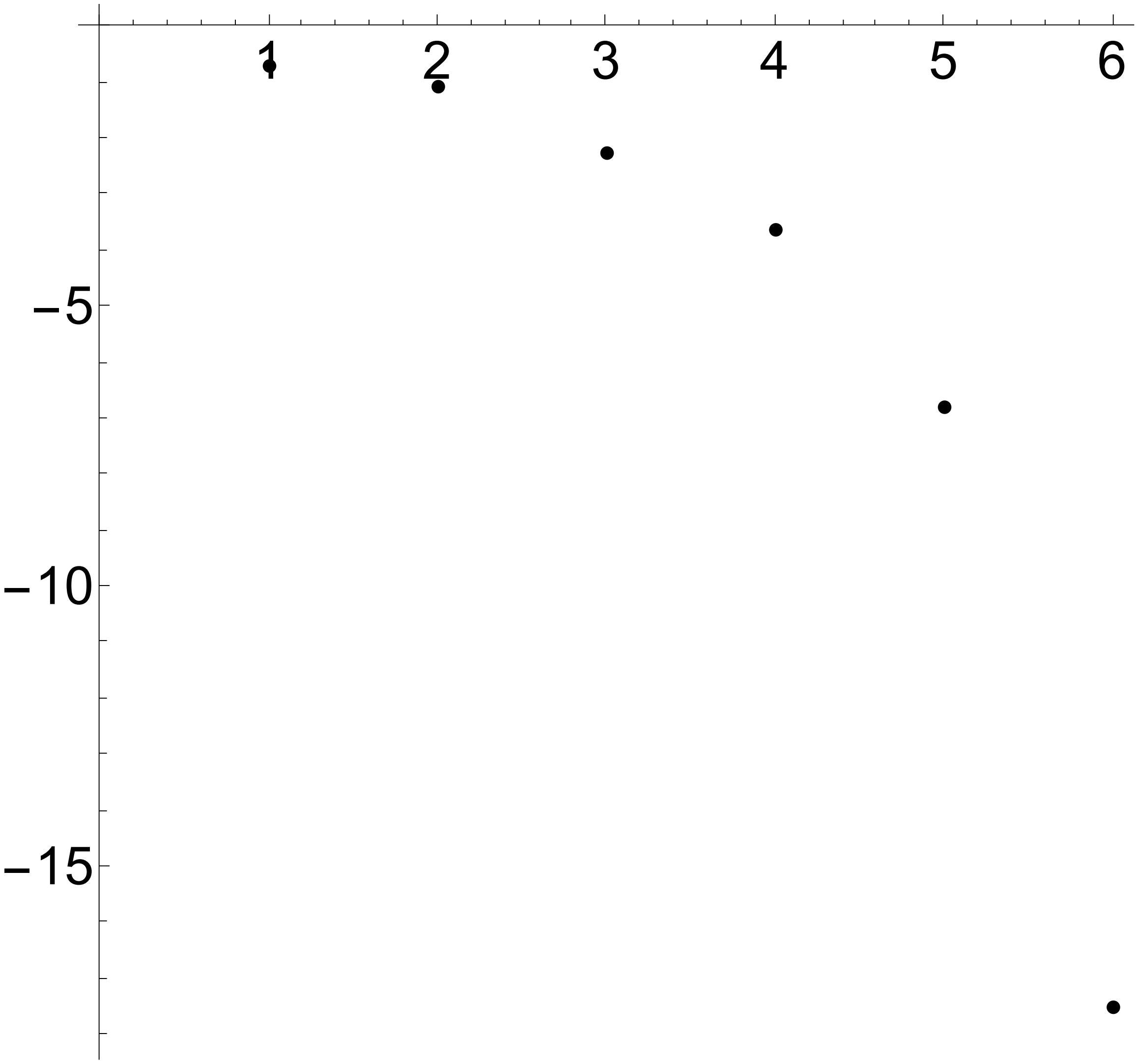

In[12636]:=

```
ListPlot[gsuErrt, AxesStyle → Directive[Black, 28], PlotStyle → {Black, Thick}]
```

Out[12636]=

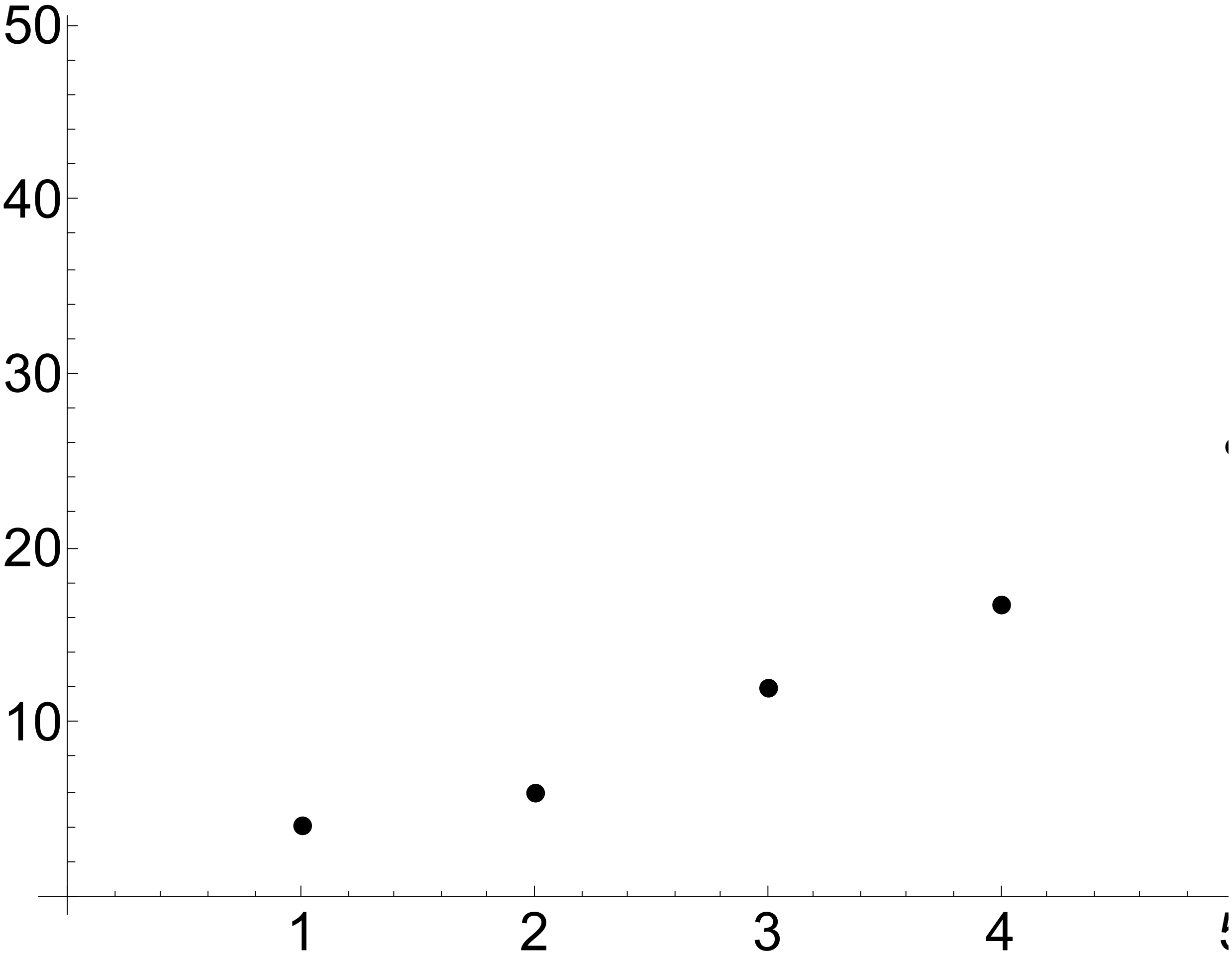

In[12637]:=

```
ListPlot[OgmErrt, AxesStyle → Directive[Black, 28],
 PlotStyle → {Black, Thick}, ImageSize → 600, AspectRatio → 1]
```

Out[12637]=

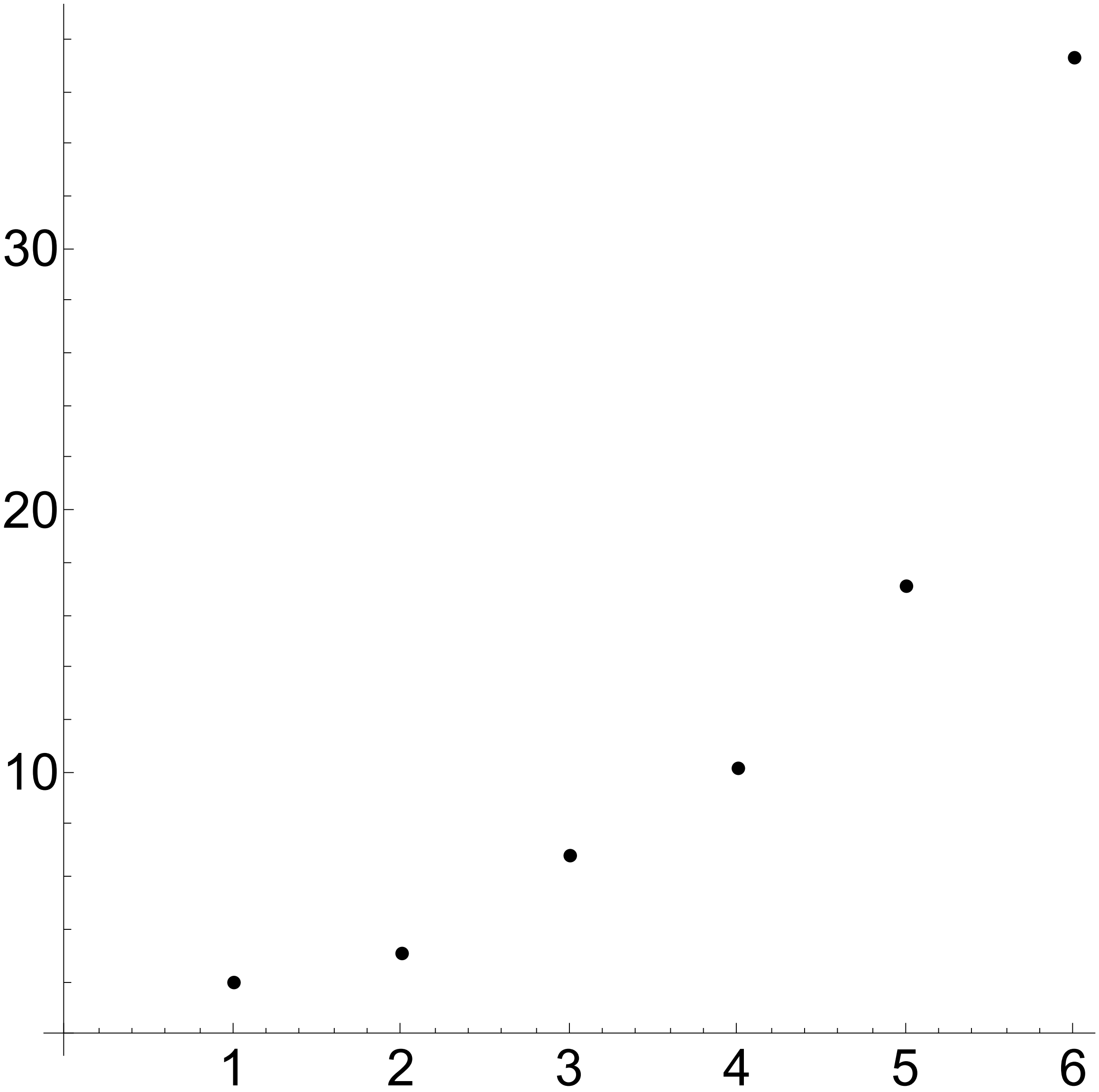

In[12638]:=

```
ListPlot[OgmRefErrt, AxesStyle → Directive[Black, 28],
 PlotStyle → {Black, Thick}, ImageSize → 600, AspectRatio → 1]
```

Out[12638]=

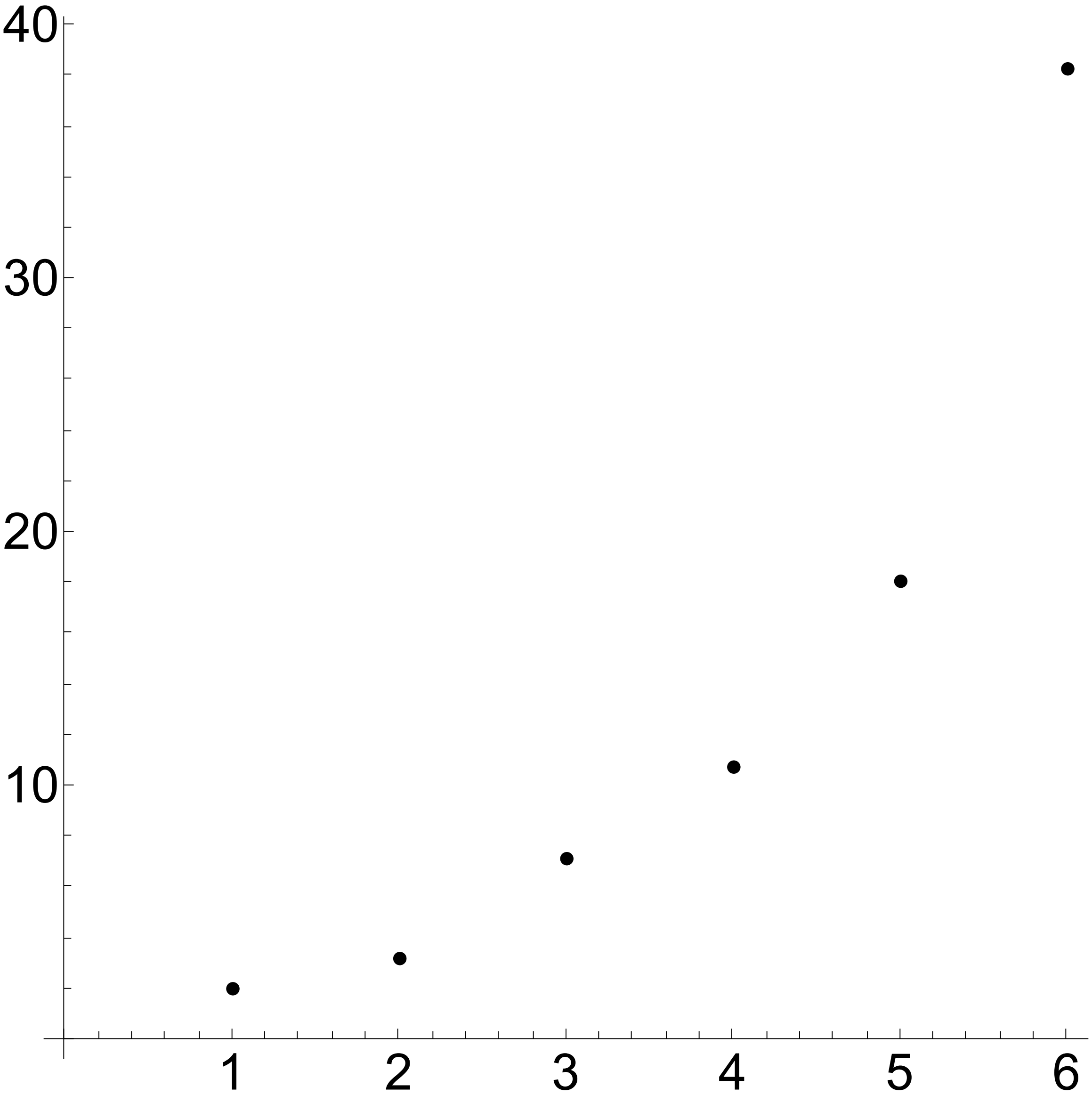

In[12639]:=

```
ListPlot[OgmCorErrt, AxesStyle → Directive[Black, 28],
 PlotStyle → {Black, Thick}, ImageSize → 600, AspectRatio → 1]
```

Out[12639]=

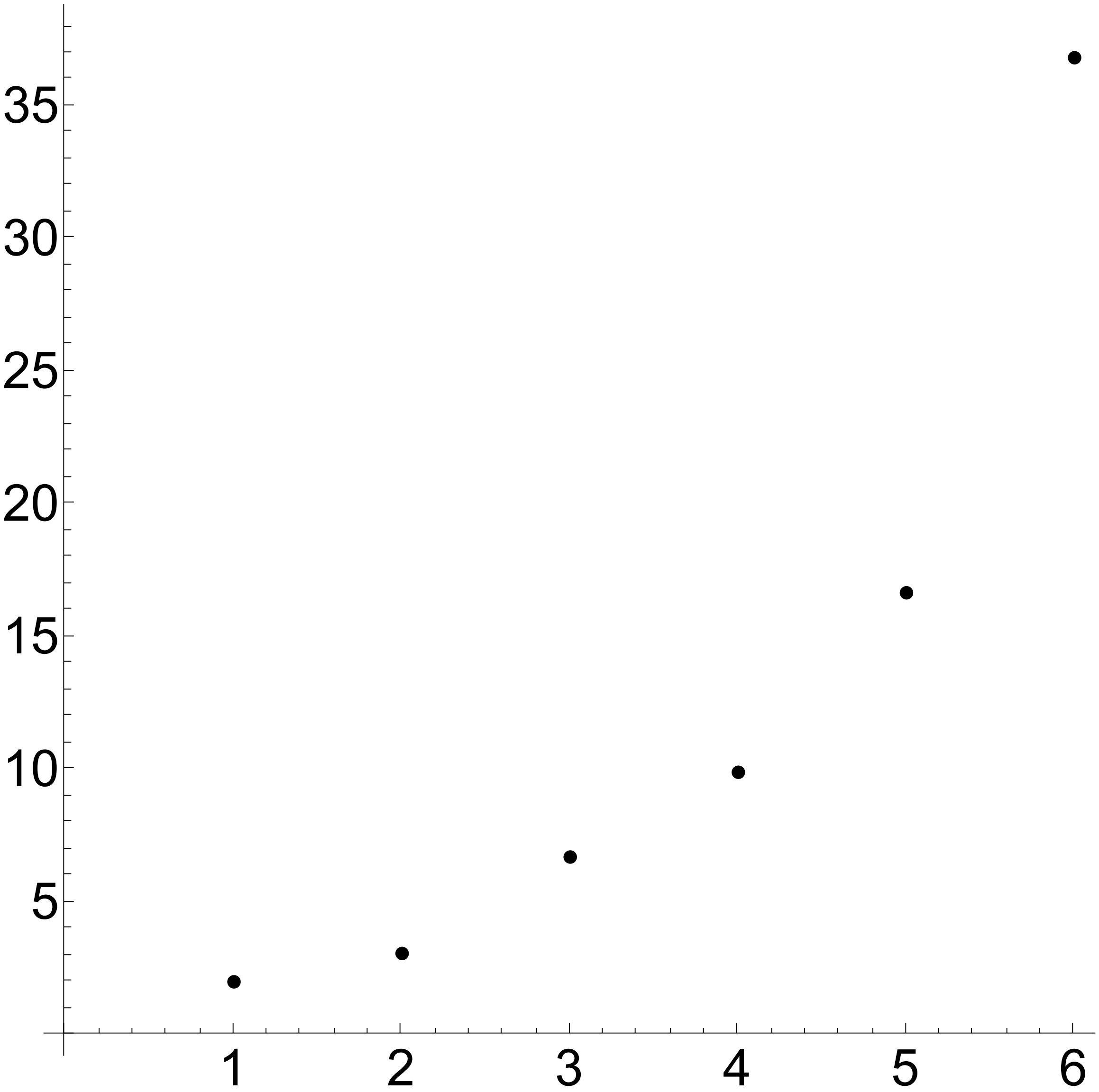

In[12640]:=

```
ListPlot[RMSEUT, AxesStyle → Directive[Black, 28],
 PlotStyle → {Black, Thick}, ImageSize → 600, AspectRatio → 1]
```

Out[12640]=

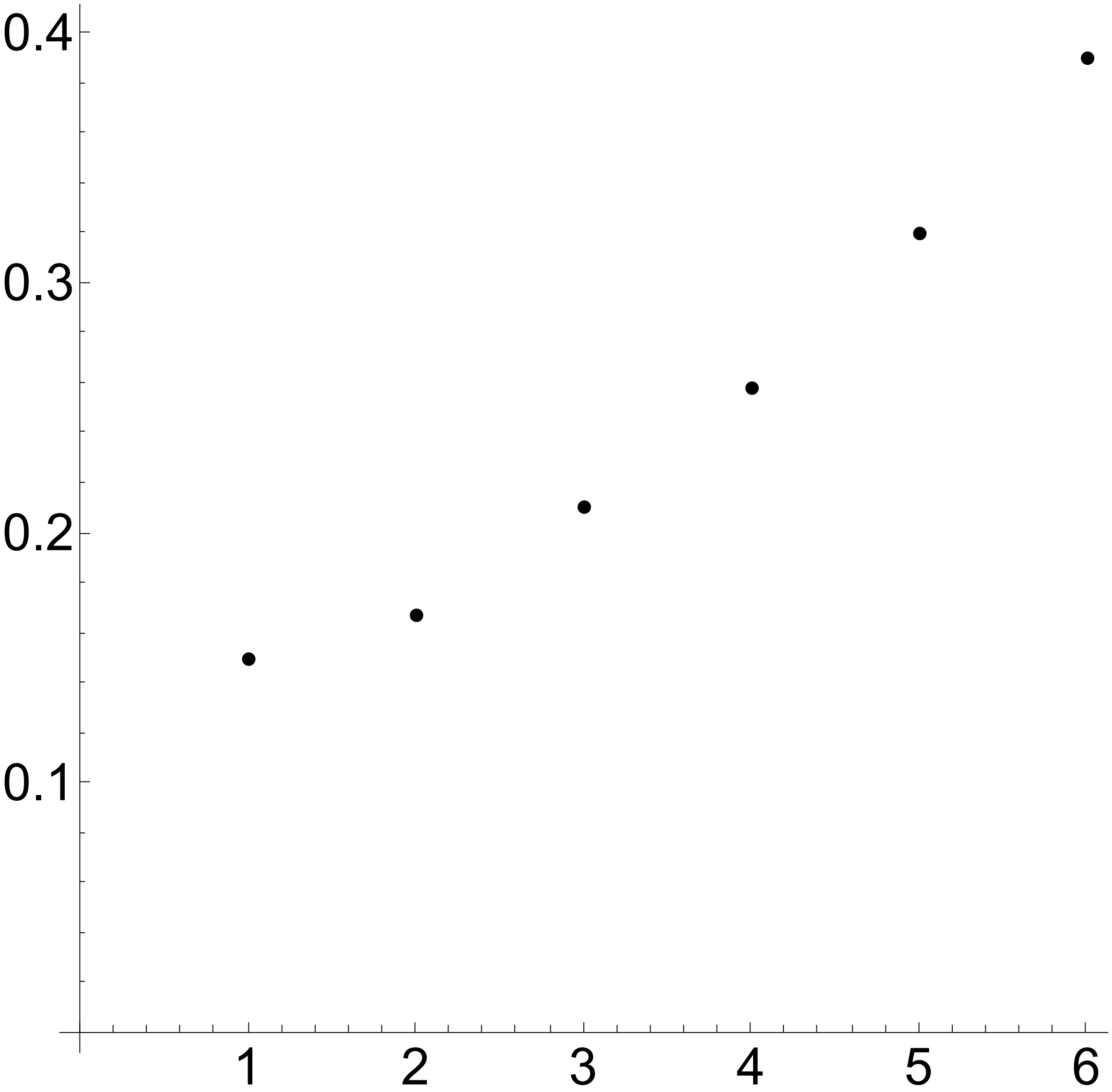

In[12641]:=

```
ListPlot[Transpose[{100 NRMSEUT, gsuErrt}],
 AxesStyle → Directive[Black, 28], PlotStyle → {Black, Thick}]
```

Out[12641]=

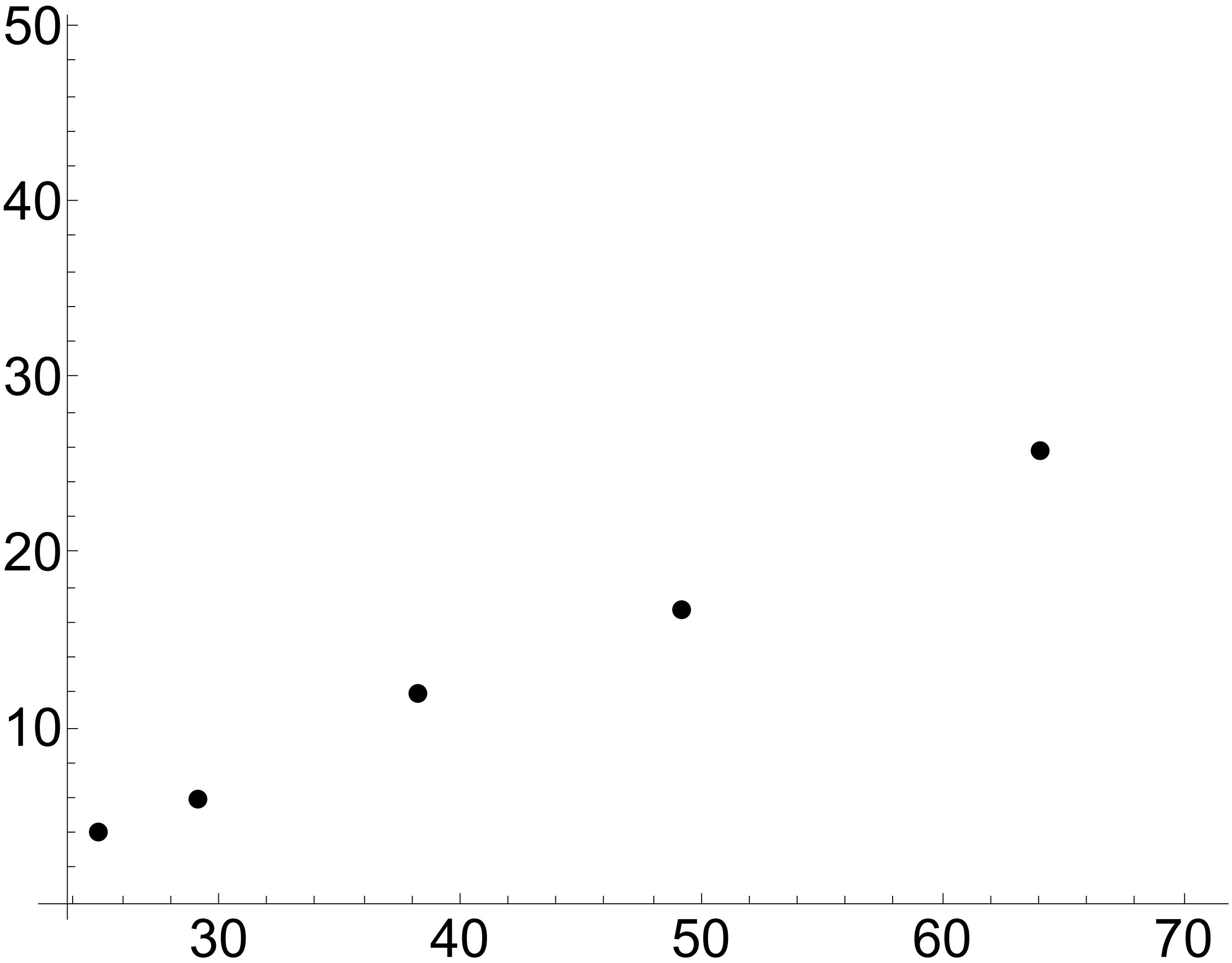


In[12642]:=

```
ListPlot[100 NRMSELT, AxesStyle → Directive[Black, 28], PlotStyle → {Black, Thick}]
```

Out[12642]=

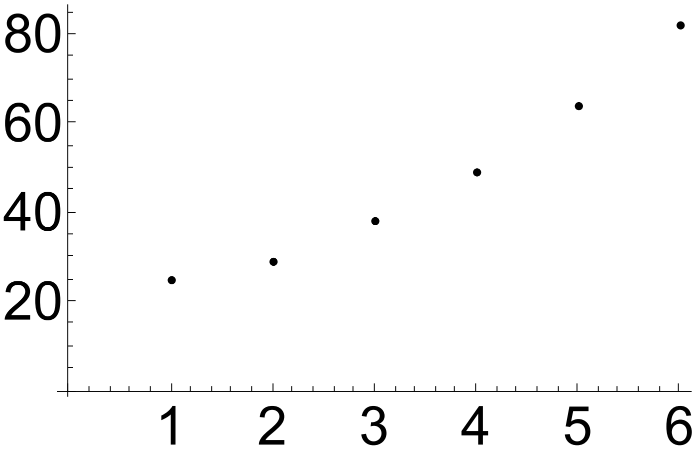

In[12643]:=

```
ListPlot[RMSELT, AxesStyle → Directive[Black, 28], PlotStyle → {Black, Thick}]
```

Out[12643]=

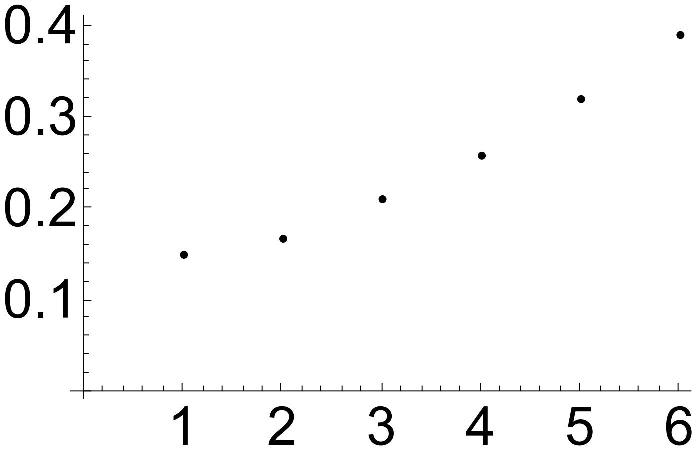
