## Supporting Information Figures for "Ghosts in the machine: Shifting distributions of temperature and stomatal aperture manifest as artifactual behavior in leaf gas exchange variables"

**The following Supporting Information is availabel for this article:**

**Fig. S1** Trajectory and error due to increasing variance in a unimodal normal distribution.

**Fig. S2** Trajectories and error for a disaligned asymmetric bimodal case.

**Fig. S3** Trajectories and error for a disaligned symmetric bimodal case.

**Fig. S4** Trajectories and error for a disaligned symmetric skewed case.

**Fig. S5** Inverted CO_2_ gradient as supper surface stomata close.

**Notes S1** Sequences of distributions for each figure.

**Notes S2** Mathematica code for anisothermal hypostomatous case.

**Notes S3** Mathematica code for isothermal hypostomatous case.

**Notes S4** Mathematica code for isothermal amphistomatous case.

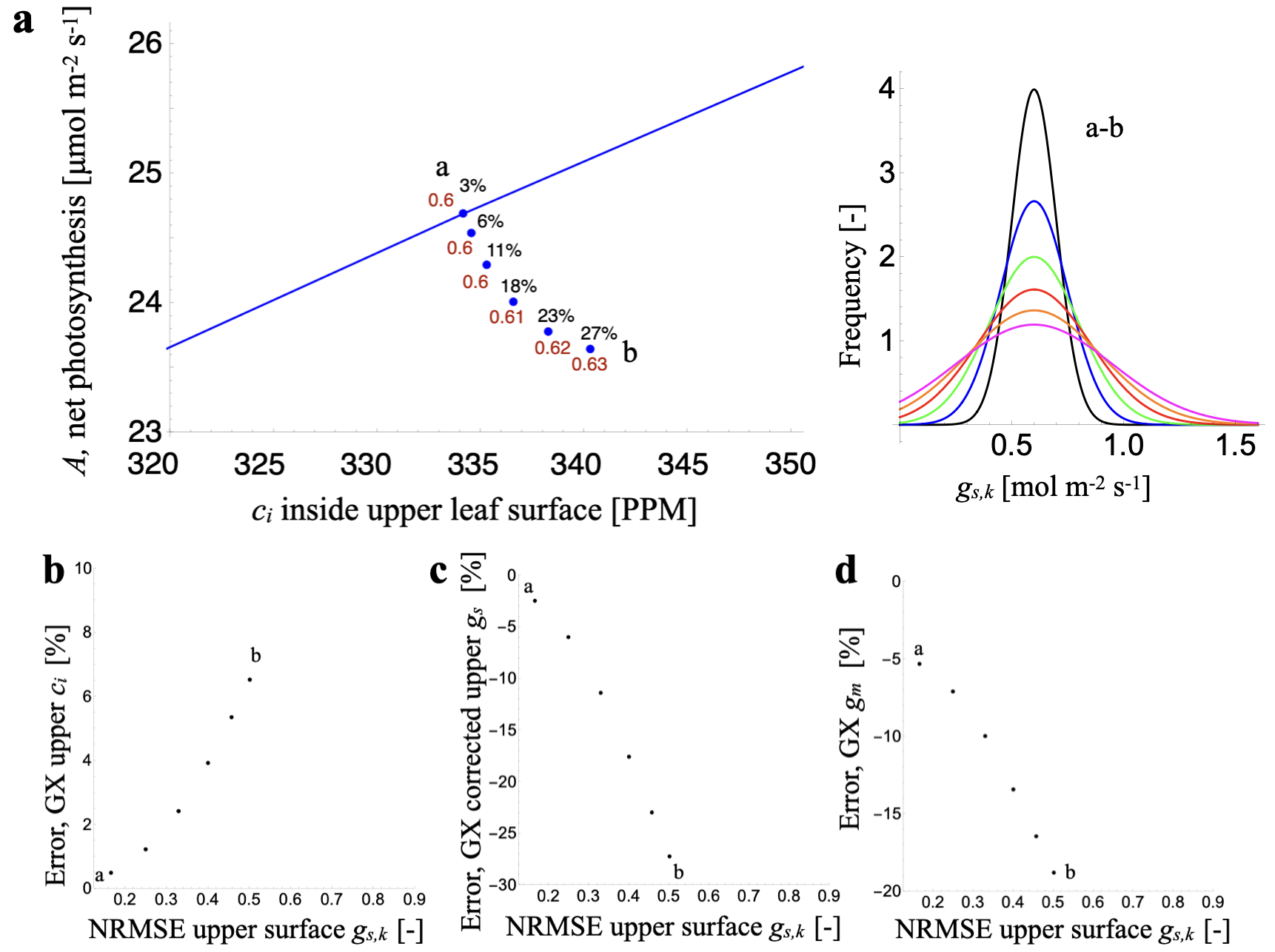

**Figure S1** *A/c_i_* behavior and biases in gas exchange inferences due to an increasing Normalized Root Mean Square Error (~ 0.1 to 0.5) for normally distributed stomatal conductances *g_s_*. **a** *A/c_i_* points in path **a-b** move in a downward normal direction from the reference curve based on the initial state, then skewing toward higher *c_i_* as the spreading distributions in **a-b** cross zero: quantities in red are the true mean *g_s_* for the upper surface (mol m^-2^ s^-1^), black percentiles are the errors associated with the gs forcing *A/c_i_* points back to the reference curve. Over-estimates of upper *c_i_* remain under 10% (b), as corrected upper surface *g_s_* underestimates true mean *g_s_* by up to 27% (c). Mesophyll conductance underestimates evolve to over 30%.

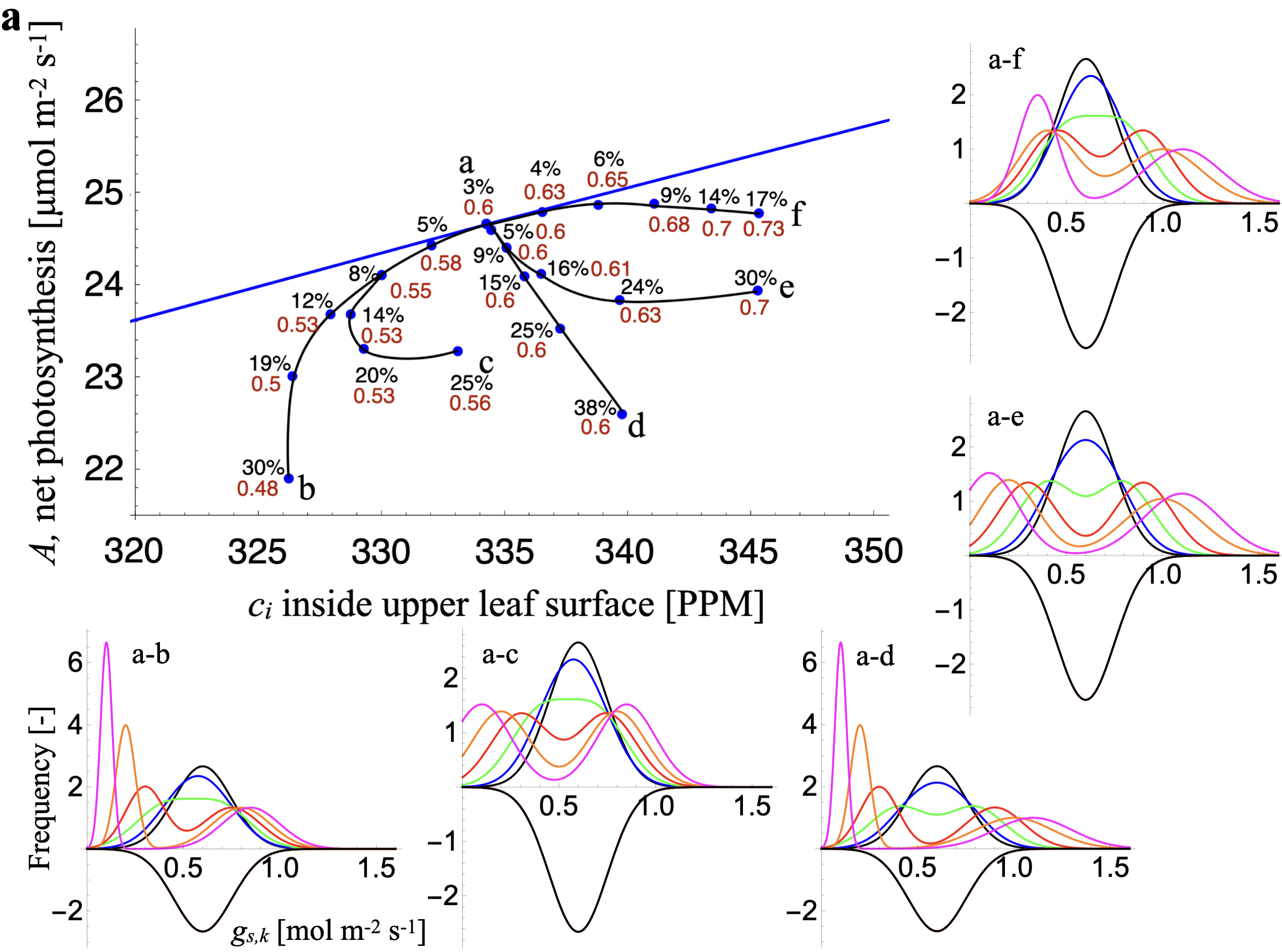

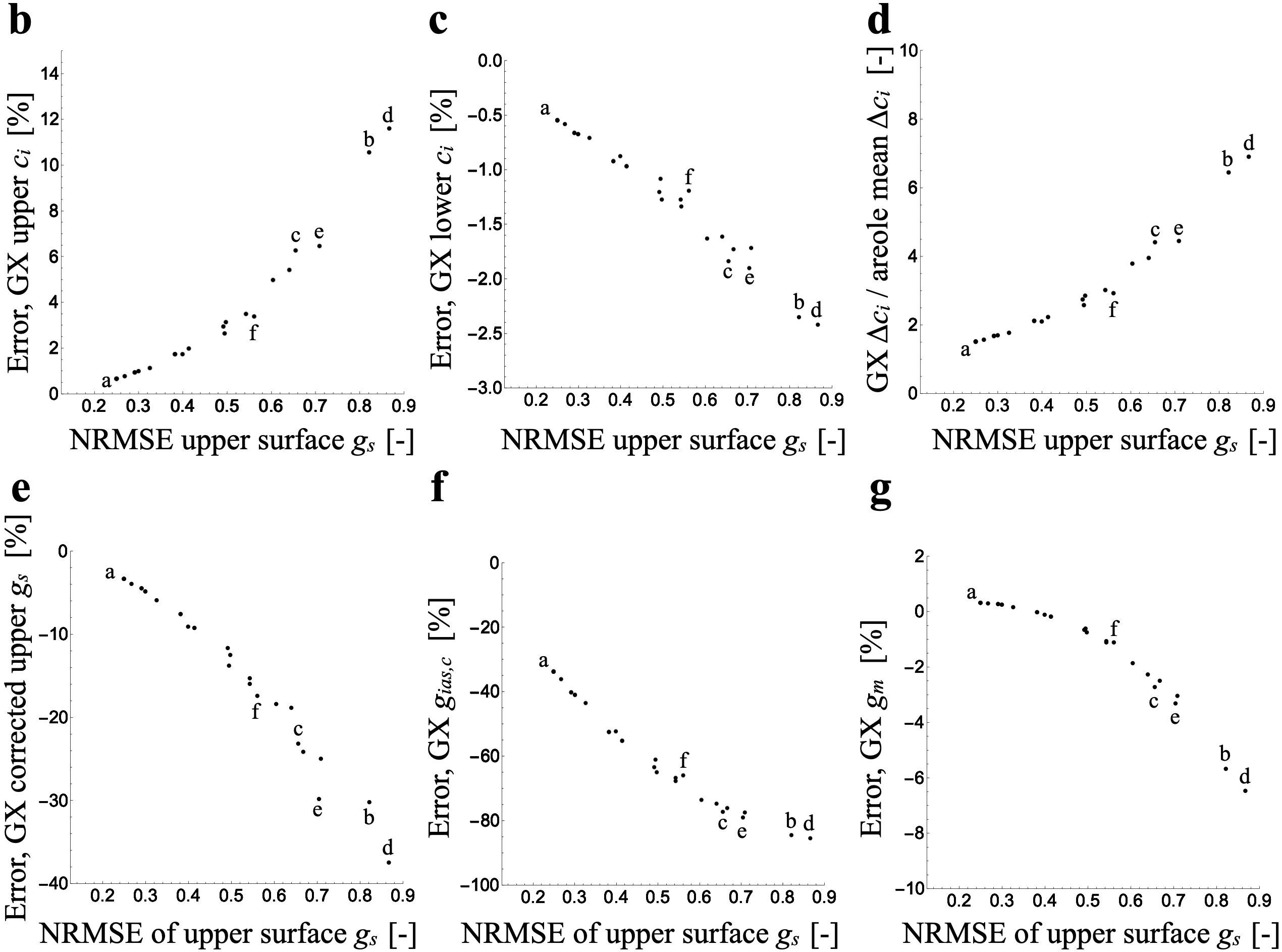

**Figure S2** The effect of an increasing dispersion of areole stomatal conductances *g_s,k_* on standard gas exchange calculations (GX) of *A/c_i_* curves, *CO_2_* concentrations and internal conductances, due to transitions from normal symmetric to bimodal asymmetric disaligned distributions. **a** Five different trajectories in *A/c_i_* space as the distribution of *g_s,k_* evolves through six states (black to blue, green, red, orange, magenta: positive and negative frequencies map to the upper and lower surfaces respectively) from the initial symmetric normal state (point a) toward greater dispersion (terminal points b,c,d,e,f). The blue line represents the GX reference *A/c_i_* curve for the intial state; GX stomatal conductance *g_s_* values for each state/point along the five trajectories are given in red, mol m^-2^ s^-1^, and apparent percent errors in *g_s_* implied by the reference curve are in black. **b** Error in the GX calculation of *c_i_* inside the upper leaf surface relative to the true areole mean, as a function of the normalized root mean square error (NRMSE) of upper surface *g_s,k_*. **c** Error in the GX estimate of *c_i_* due to the assumption that lower *c_i_* equals *c_L_* when net lower *A* is zero, relative to the true areole mean. **d** The resulting GX estimate of Δ*c_i_* between the upper and lower leaf surfaces normalized by mean areole Δ*c_i_*. **e** Apparent errors in upper leaf surface $g_{s}$if 'corrected' to the *A/c_i_* curve. **f** Error in the GX estimate of the conductance to *CO_2_* of the intercellular air space *g_ias,c_*. **g** Error in the GX estimate of mesophyll conductance *g_m_*. Switching from aligned (high upper *g_s,k_* matched to high lower *g_s,k_*) to diasligned (high upper *g_s,k_* matched to low lower *g_s,k_*) distributions has no effect on upper surface quantities (b,e) but causes errors in lower ci to change sign, which leads to large errors in Δ*c_i_* but lower errors in *g_m_*.

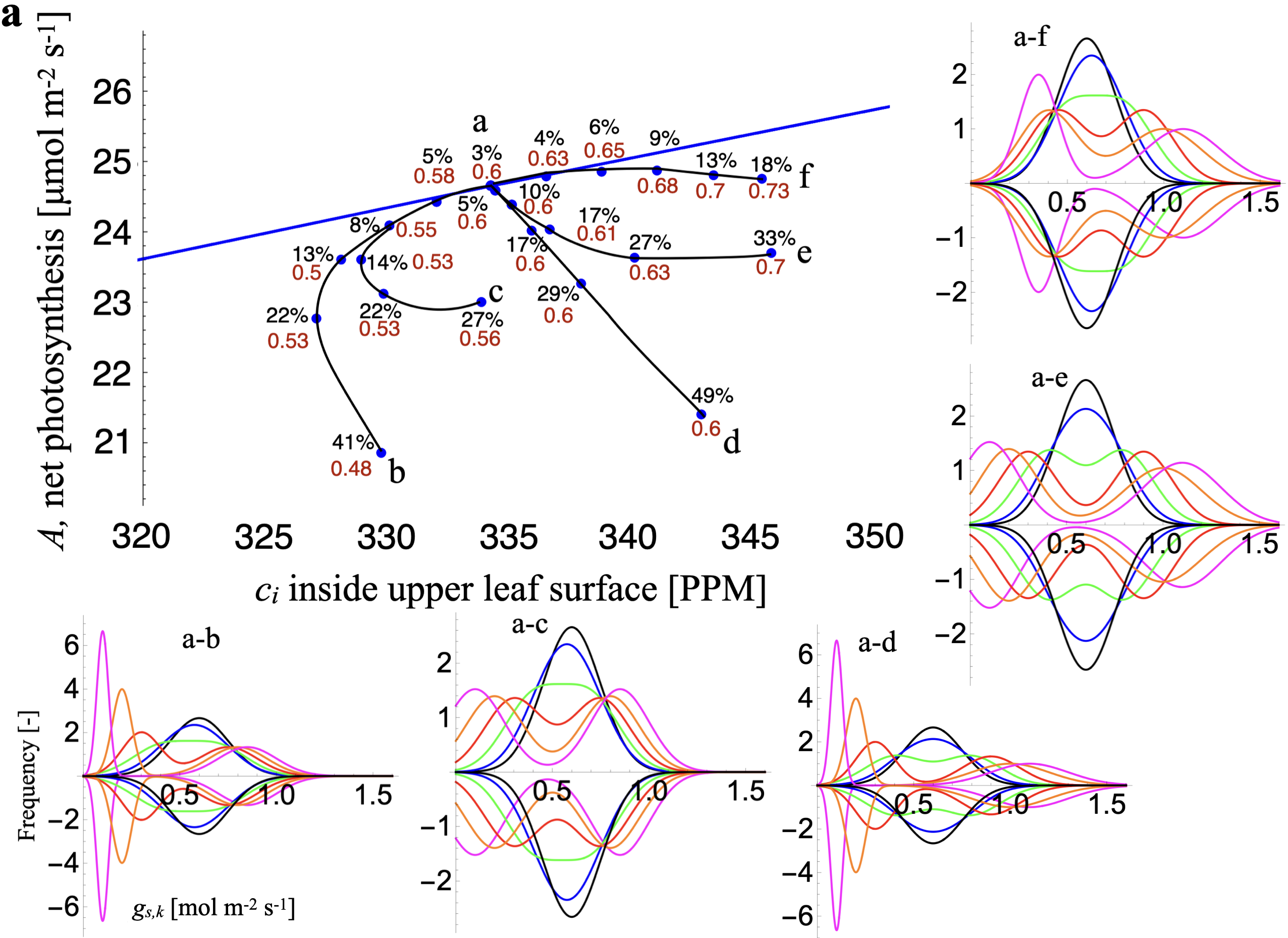

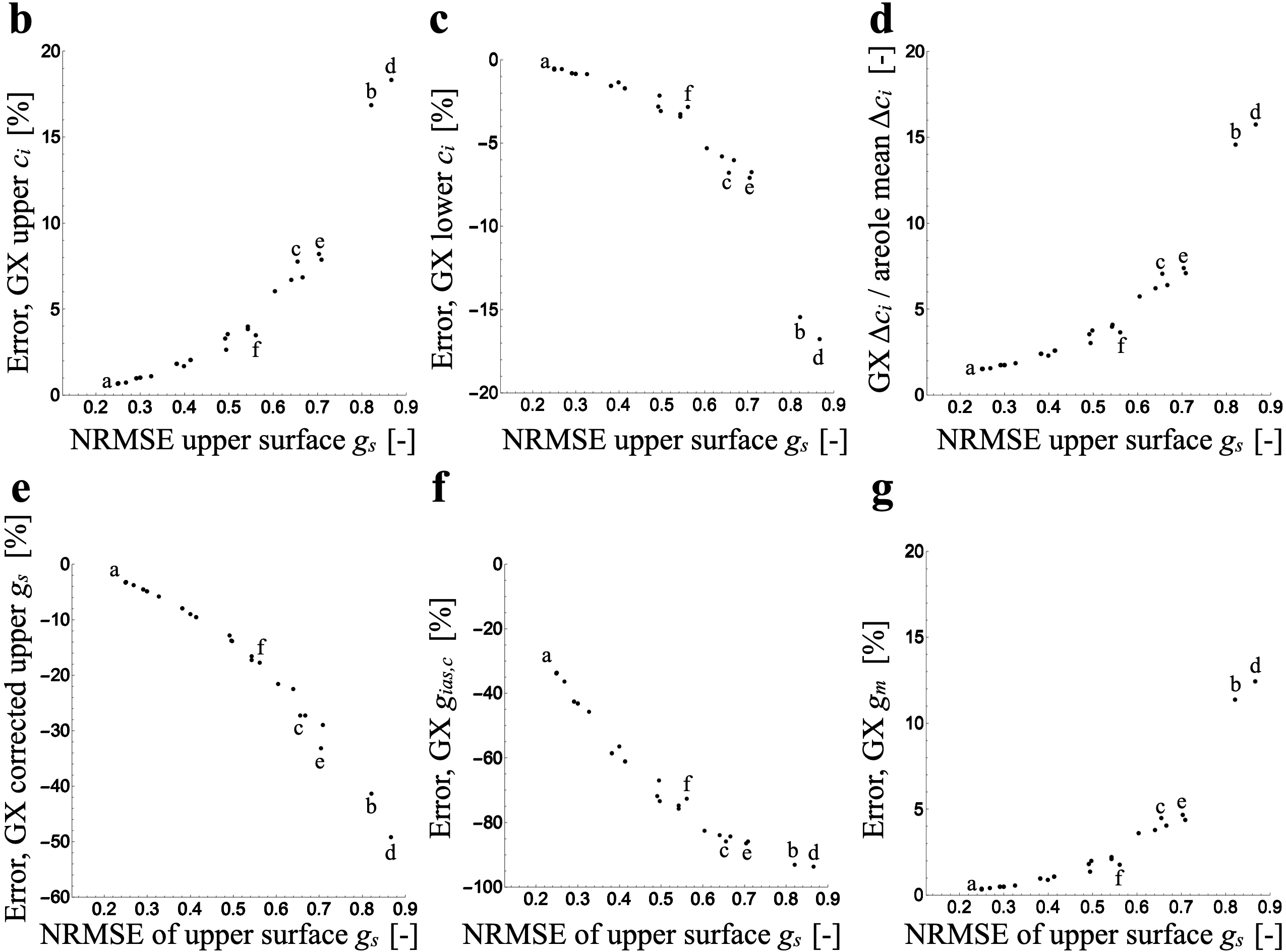

**Figure S3** The effect of an increasing dispersion of areole stomatal conductances *g_s,k_* on standard gas exchange calculations (GX) of *A/c_i_* curves, *CO_2_* concentrations and internal conductances, due to transitions from normal symmetric to bimodal symmetric disaligned distributions. **a** Five different trajectories in *A/c_i_* space as the distribution of *g_s,k_* evolves through six states (black to blue, green, red, orange, magenta: positive and negative frequencies map to the upper and lower surfaces respectively) from the initial symmetric normal state (point a) toward greater dispersion (terminal points b,c,d,e,f). The blue line represents the GX reference *A/c_i_* curve for the intial state; GX stomatal conductance *g_s_* values for each state/point along the five trajectories are given (red, mol m^-2^ s^-1^) as well as apparent errors in *g_s_* implied by the reference curve (black, percent). **b** Error in the GX calculation of *c_i_* inside the upper leaf surface versus the areole mean, as a function of the normalized root mean square error (NRMSE) of areole upper surface *g_s_*. **c** Error in the estimate of *c_i_* due to the assumption that lower *c_i_* equals *c_L_* when net lower *A* is zero, versus the true areole mean. **d** The resulting GX estimate of Δ*c_i_* between the upper and lower leaf surfaces normalized by the mean areole Δ*c_i_*. **e** Apparent errors in upper leaf surface $g_{s}$if 'corrected' to the *A/c_i_* curve. **f** Error in the GX estimate of the conductance to *CO_2_* of the intercellular air space *g_ias,c_*. **g** Error in the GX estimate of mesophyll conductance *g_m_*. Switching from aligned (high upper *g_s,k_* matched to high lower *g_s,k_*) to diasligned (high upper *g_s,k_* matched to low lower *g_s,k_*) distributions causes a change in the sign of errors in lower *c_i_* that drives an order of magnitude error increase in errors in Δ*c_i_*; errors in *g_ias,c_* double, while those in *g_m_* double and change sign, all relative to the aligned case.

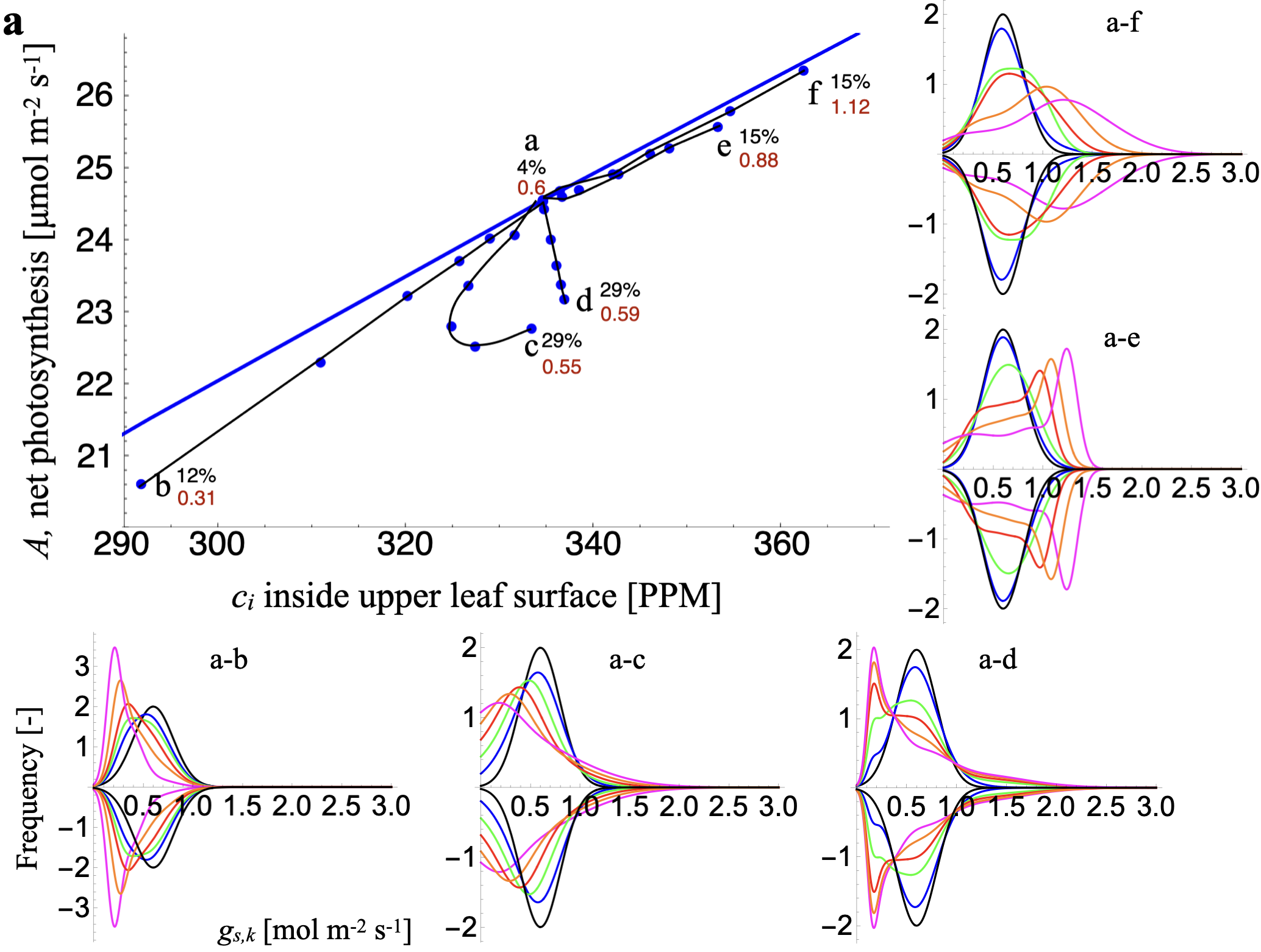

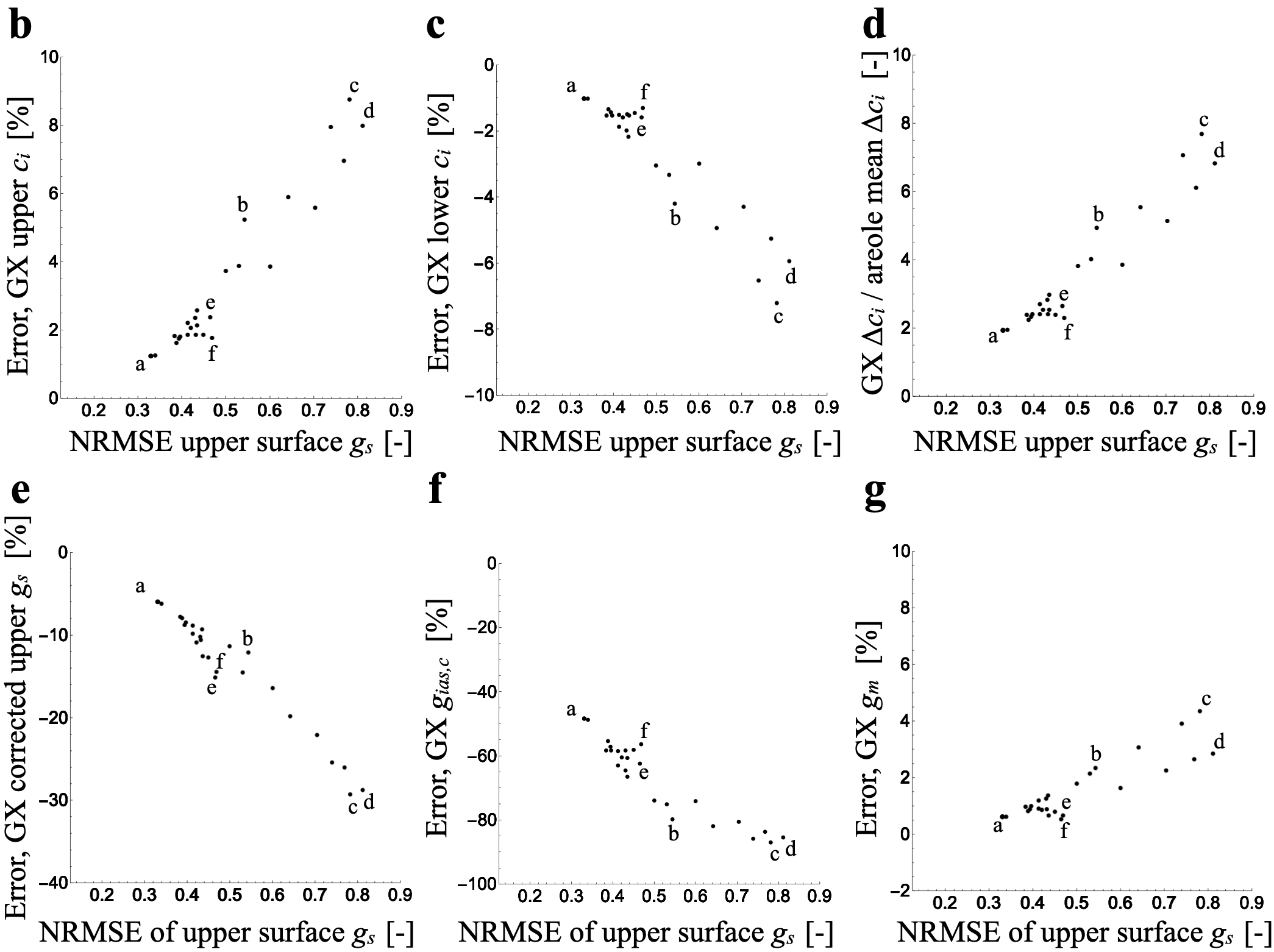

**Figure S4.** The effect of an increasing dispersion of areole stomatal conductances *g_s,k_* on standard gas exchange calculations (GX) of *A/c_i_* curves, *CO_2_* concentrations and internal conductances, due to increasingly skewed symmetric disaligned distributions of *g_s,k_*. **a** Five different trajectories in *A/c_i_* space as the distribution of *g_s,k_* evolves through six states (black to blue, green, red, orange, magenta: positive and negative frequencies map to the upper and lower surfaces respectively) from the initial symmetric normal state (point a) toward greater dispersion (terminal points b,c,d,e,f). The blue line represents the GX reference *A/c_i_* curve for the intial state; GX stomatal conductance *g_s_* values for each state/point along the five trajectories are given (red, mol m^-2^ s^-1^) as well as apparent errors in *g_s_* implied by the reference curve (black, percent). **b** Error in the GX calculation of *c_i_* inside the upper leaf surface versus the areole mean, as a function of the normalized root mean square error (NRMSE) of areole upper surface *g_s,k_*. **c** Error in the GX estimate of *c_i_* due to the assumption that lower *c_i_* equals *c*_L_ when net lower *A* is zero, versus the true areole mean. **d** The resulting GX estimate of Δ*c_i_* between the upper and lower leaf surfaces normalized by the mean areole Δ*c_i_*. **e** Apparent errors in upper leaf surface $g_{s}$if 'corrected' to the *A/c_i_* curve. **f** Error in the GX estimate of the conductance to *CO_2_* of the intercellular air space *g_ias,c_*. **g** Error in the GX estimate of mesophyll conductance *g_m_*. Switching from aligned (high upper *g_s,k_* matched to high lower *g_s,k_*) to diasligned (high upper *g_s,k_* matched to low lower *g_s,k_*) distributions causes a change in the sign of errors in lower *c_i_* that drives an order of magnitude error increase in errors in Δ*c_i_*, and errors in *g_ias,c_* double. Errors in *g_m_* that were large and negative in the aligned case now in the disaligned case switch to positive and reduced in magnitude.

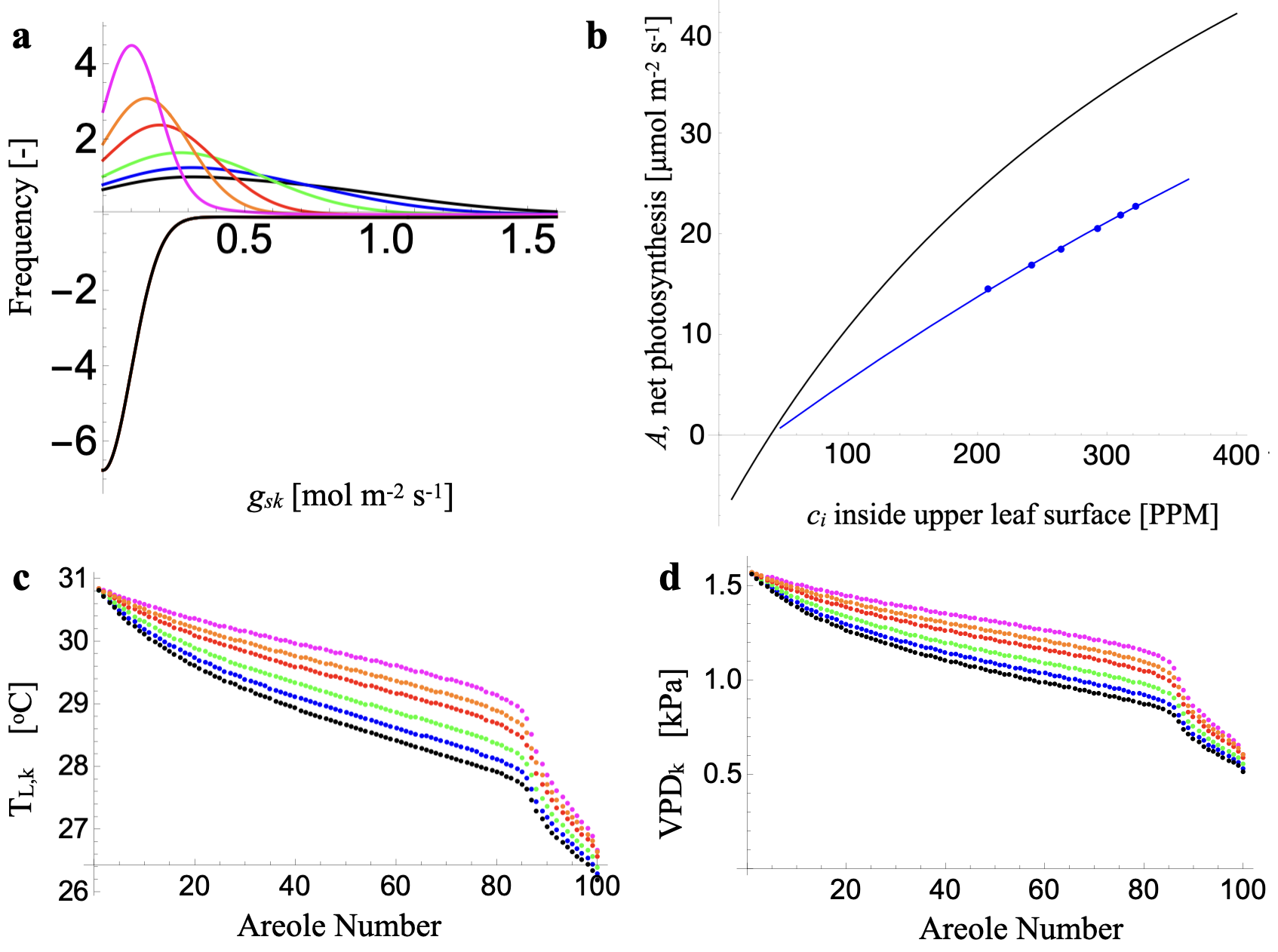

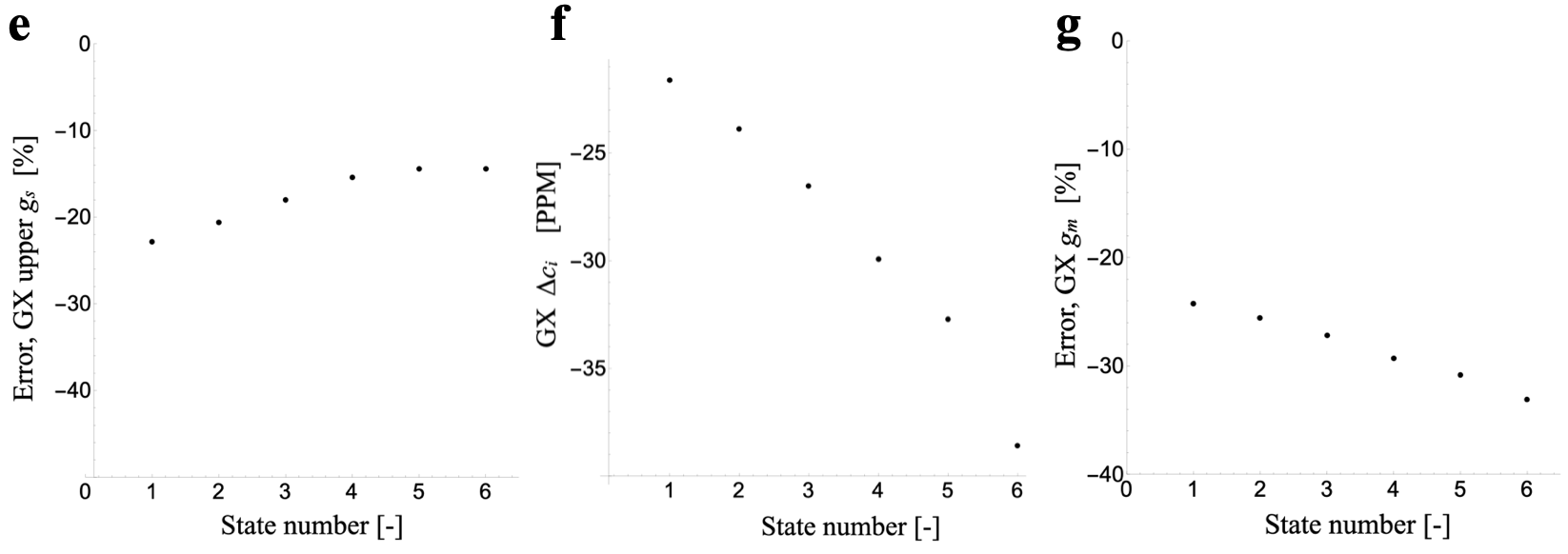

**Figure S5**. Temperature distribution effects on apparent CO_2_ gradient inversions through the leaf thickness. An upper surface closing sequence (**a**) accounting for temperature effects, in the limit of thermally isolated areoles, shows some important differences compared to the same isothermal g sequence in **Fig. 8**. **b** The *A/c_i_* behavior of all six states converges on a single curve, while temperature differences across the leaf span over 4 ^o^C (**c**) and VPD spans 1 kPa (**d**). As a consequenc of the distribution of VPD, stomatal conductances reported by gas exchange underestimated true upper surface means by ~15 to 20%. Versus the isothermal case, apparent negative Δ*c_i_* between the leaf surfaces increased four-fold (**f**), while errors in gas exchange mesophyll conductance moderated slightly (**g**).
